# Forward genetic analysis of anti-trypanosomal nitroaromatic drugs reveals novel genes and pathways of survival

**DOI:** 10.64898/2026.12.02.770798

**Authors:** K. Faussete, PS. Lee, K. Berg, P. Berry, I. Durante, L. Gershman, H. Ramirez, A. Shome, F. Dumetz, GA. Hovel-Miner

## Abstract

Infections with trypanosome parasites are commonly treated with nitroaromatic drugs. Nifurtimox and benznidazole are the primary therapeutics against American trypanosome infections (Chagas disease). Recently fexinidazole was approved as the first oral monotherapy against Human African Trypanosomiasis (HAT, sleeping sickness). Anti-trypanosomatid Nitrodrugs (benznidazole, nifurtimox, and fexinidazole) are activated by the parasite’s bacteria-like nitroreductase (NTR) into bioreactive forms that can increase reactive oxygen species (ROS) and damage biomolecules including DNA, proteins, and lipids. Despite similarities in their chemistry and anticipated trypanocidal consequences, the primary target of each drug is unknown. While NTR mutations are associated with resistance, additional sources of nitroaromatic drug resistance have been indicated but not identified. It is not known how each drug ultimately results in parasite killing. This study employed novel forward genetic approach to identify genes whose expression can promote trypanosome survival during benznidazole, nifurtimox, and fexinidazole treatment in vitro. The *Trypanosoma brucei* Inducible Expression Library (TbIEL) is an ORFeome-base forward genetic screening tool that permits the isolation and identification of parasites harboring ORFs whose expression promotes survival. Here we applied the TbIEL to nitroaromatic drug genetic screening and identified ORFs that promote benznidazole (123), nifurtimox (154), and fexinidazole (42) survival. Collectively, this resulted in a combined set of 187 nitrodrug survival promoting genes, with each drug having both unique and shared genes. Among them we identified a shared set of 28 statistically significantly overrepresented ORFs whose expression resulted in survival in all three nitroaromatic drugs. Analysis of the GO Functions and subcellular localizations of the resulting proteins identified putative resistance pathways including: mitochondrial redox, management of damaged proteins, and signaling cascades. Including the identification of a previously predicted biochemical pathway anticipated to manage glyoxal stress, a known aspect of benznidazole cytotoxicity. The findings here are consistent with previous trypanocidal predictions while adding significantly greater granularity to our understanding of the how nitroaromatic drugs impact cells. Further, the genes and pathways identified here, many for the first time, represent a powerful new tool toward deeper understanding of trypanosome functional biology and future drug design.

## INTRODUCTION

Nitroaromatic drugs are critical therapeutics in the treatment of trypanosomatid infections. Trypanosomes are unicellular protists in the group kinetoplastida that cause the significant human diseases: African trypanosomiasis (*Trypanosoma brucei spp.*), American trypanosomiasis (Chagas disease, *Trypanosoma cruzi*), and Leishmaniases (*Leishmania spp.*)^1^. Benznidazole (BENZ) and Nifurtimox (NIF) have been used to treat Chagas disease for over half a century^2^. In the past decade, the importance of nitroaromatic drugs in the treatment of Human African Trypanosomiasis (HAT) has expanded with the addition of Fexinidazole (FEX) as the first oral monotherapy (as opposed to IV administered medicines) and Nifurtimox Eflornithine Combination Therapy (NECT)^3–5^. HAT infections are caused by the two subspecies *T. b. gambiense* (g-HAT) and *T. b. rhodesiense (*r-HAT). HAT begins as a bloodstream infection (stage I) and progresses to an infection of the central nervous system (stage II), which results in a parasite infection in the brain, and ultimately, death^6^. FEX was added to the treatment regimen for second stage HAT because the standard therapy, melarsoprol, is highly toxic, resulting in encephalopathy in 10% of patients^7^.

Unlike many other anti-trypanosomatid drugs that required active transport for cell entry, nitroaromatic drugs appear to enter the cell via passive diffusion^8^. Once in the cell, these Nitrodrugs must be activated by the trypanosome-specific bacterial-like nitroreductase enzyme (NTR) ^2^. The trypanosome NTR was localized to mitochondrion, thus the prodrugs must also enter the organelle for activation^9^. Because BENZ, NIF, and FEX (and its second-stage metabolites) are uncharged, lipophilic, small molecules they likely cross the mitochondrial membrane without active transport^2^. NTR activation of nitroaromatic prodrugs in trypanosomes occurs through sequential two-electron reduction of nitro groups to produce amines via nitroso and hydroxylamine intermediates^10^. Incubation of trypanosome NTR with nifurtimox resulted in the formation of bioreactive unsaturated and saturated open-chain nitriles^11^. Whereas benznidazole bioactivation by trypanosome NTR formed a dihydro-dihydroxyl imidazole which exists in equilibrium with glyoxal and guanidine products, where glyoxal is highly toxic and capable of modifying biomolecules including nucleotides^12^. Open-chain nitriles, arising from NIF activation, can damage DNA, proteins, and lipids, which occur primarily through reversible covalent interactions including thiol attack, which can both damage molecules directly and strip the cell of antioxidant defenses^13^. The glyoxal formed by BENZ activation is highly reactive due to its aldehyde groups that undergo hydration and autoxidation in aqueous environments resulting in damage to proteins (selective attacks on arginine, lysine, and cysteine), lipids, and nucleic acids; particularly in the form of guanine^14^. The specific chemical outcomes of FEX activation by NTR have not be determined in vitro, but they are predicted to similarly damage biomolecules and have been shown to result in ROS stress, DNA synthesis inhibition, and DNA damage formation^15^.

Natural resistance and spontaneous resistance in vitro have been reported for nitroaromatic drugs and are commonly, but not exclusively, associated with NTR mutations and genomic deletions^9,16,17^. Additional resistance mutants have been isolated in vitro that appear independently of NTR mutations^16–18^. Chagas diseases is an emerging human infection in the US and is now endemic to many southern states^19^. While the importance of NTR mutations to resistance has been established, many of the genes and proteins underlying nitroaromatic trypanocidal activity are yet to be determined.

Trypanosomatids are early branching eukaryotes that diverged from the eukaryotic lineage more than 500 million years ago^20^. This results in genomes that contain nearly 50% hypothetical genes, resulting large gaps in our understanding of their functional biology with many pathways either undefined or poorly understood. To date, unique trypanosome biology represents a largely untapped resource for drug design. Most anti-trypanosomatid therapeutics were identified empirically based on parasite toxicity. While trypanosome genomes are highly divergent from much of life, among the group kinetoplastida, many core genomic functions and protein domains are conserved^21^.

*Trypanosoma brucei brucei* is a livestock pathogen that is closely related to the human infectious forms (g-HAT & r-HAT) and the most well-studied and genetically tractable among kinetoplastida. We have developed a forward genetic tool in the form of a *T. brucei* ORFeome-based Inducible Expression Library (TbIEL) that enables the identification of genes whose expression promotes specific phenotypes^22^. This tool has proven highly informative in the identification of genes that promote survival during drug treatment and in a previously published melarsoprol screen was able to identify the rate-limiting step of a key biosynthetic process^22^. Thus, the TbIEL can be utilized to uncover novel and potentially druggable biology in *T. brucei* and related parasites.

Here we have applied the TbIEL to the analysis of nitroaromatic drug resistance in forward genetic screens for Benznidazole, Nifurtimox, and Fexinidazole. Identification of genes whose inducible expression promotes Nitrodrug survival can further delineate the biological impacts of drug treatment, elucidate novel pathways of resistance and survival, and potentially identify new drug targets with greater specificity in parasite killing than the broadly toxic nitroaromatic drugs. This study was specifically interested in the identification of survival pathways that were common among Nitrodrugs to identify unified pathways of resistance. Of equal interest, the identification of proteins that are uniquely able to cause resistance to one Nitrodrug may reveal specific biochemistry associated with its mode of cell killing. To accomplish this goal, we made considerable updates and validations to the TbIEL, reported here for the first time. With new methods in hand, we identified 123 ORFs whose expression promoted BENZ survival, 154 for NIF survival, and 42 resulting in FEX survival. The identified genes did share considerable overlap, which resulted in a complete set of 187 Nitrodrug survival genes. Further, a shared set of 28 genes common among all TbIEL Nitrodrug screens was identified. The biological and functional implications of Nitrodrug survival genes and pathways will be discussed herein, as well as the identification of novel genes with potentially druggable biology.

## RESULTS

### Nitroaromatic Inducible Expression Library (IEL) Forward Genetic Screens

The *T. brucei* inducible expression library (TbIEL) is a population of parasites that was transfected with the *T. brucei* ORFeome under an inducible tetracycline promoter, where each parasite harbors one additional inducible ORF copy^22^. Collectively, a starting population of TbIEL parasites at 100,000 cells per milliliter in 100 milliliters (used in genetic screening) contains 10 million cells representing approximately 1,500 inducible copies of each ORF in the population. Here we sought to use the TbIEL to identify ORFs that promote survival during nitroaromatic drug treatment to identify novel genes and pathways of drug resistance. *T. brucei* was treated with multiple concentrations of benznidazole (BENZ), nifurtimox (NIF), and fexinidazole (FEX) to identify the ideal treatment that results in parasite death between 3 and 4 days with minimal spontaneous resistance^15^. Based on these studies we selected 180 μM for BENZ, 15 μM NIF, and 30 μM FEX, which represent approximately 6 (BENZ EC_50_ 30 μM), 5 (NIF EC_50_ 3 μM), and 10 (FEX EC_50_ 3 μM) times the EC_50_ of each drug, respectively. These empirically determined drug concentrations were applied to TbIEL-based forward genetic screens.

Fresh TbIEL parasite libraries were generated using minor modifications of the published protocol, see methods^22^. Two days prior to drug treatments, TbIEL parasites were split into 100 mL uninduced and 100 mL induced (doxycycline 2 μM) cell culture flasks. The parasites were grown to 1 million per milliliter (10 million total per condition) and on DAY 0 used to seed three biological replicates of 100,000/mL in 100 mL in each of the following conditions: 3 biological replicates untreated (INPUT, no dox/ no drug), 3 biological replicates of drug treated but not uninduced (No Dox/+Drug), and 3 biological replicates of drug treated and induced (+Dox/+Drug). Additional controls included the treated parental cell line (Landing Pad, LP) that does not harbor the TbIEL, treated with drug, which was used to observe normal (TbIEL free) parasite death (FIG. 1 – Black line on each graph). During each TbIEL screen parasite populations are counted daily and every third day collected by centrifugation and replenished with fresh media, dox, and drug as required for each screen to maintain ORF induction and drug selection. INPUT populations serve as control representing the full complement of ORFs present in TbIEL parasites and were harvested in triplicate after 2 days (FIG. 1 – Dark blue line, INPUT – Untreated TbIEL, harvested at Day 2).

**FIG. 1.**
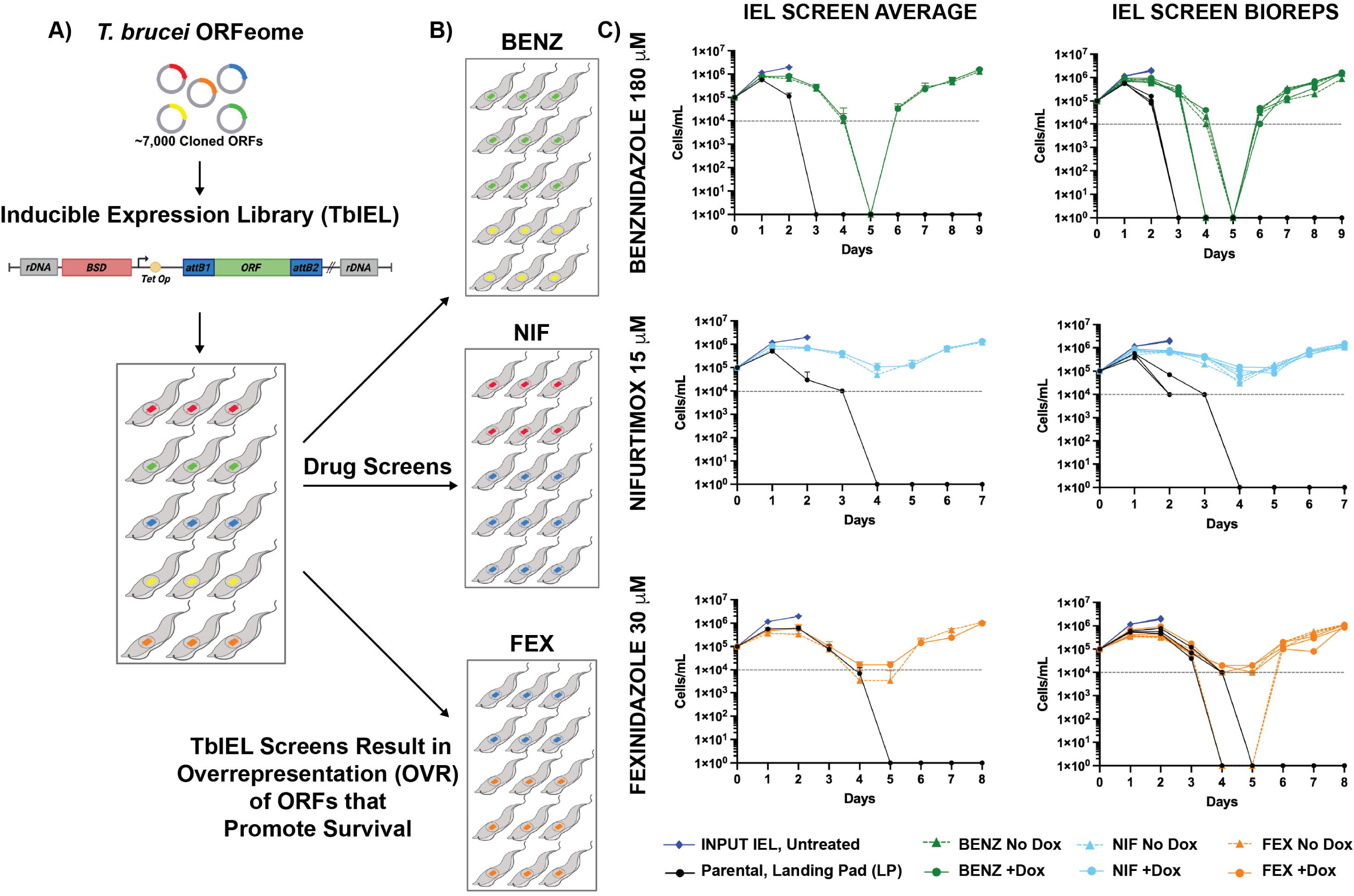
Isolation of *T. brucei* IEL survivors from nitroaromatic drug screens. A) The *T. brucei* ORFeome (REF) transfected into parasites to generate the *T. brucei* inducible expression library (TbIEL) under tetracycline inducible promoter. B) TbIEL genetic screens used lethal drug concentrations to permit the isolation of survivor populations harboring ORFs whose expression promotes survival. Resulting overrepresentation of ORFs in surviving parasites permits the identification of putative drug resistance genes. C) Nitroaromatic drug screening for BENZ (180 μM, Green), NIF (15 μM, Light Blue), and FEX (30 μM, Orange) result in death of parental parasites (Landing Pad, LP) between 3-5 days and survival in TbIEL parasites after 5 days. Left – Lines are averages of biological replicates. Right – Each biological replicate is shown for all TbIEL genetic screens.

In BENZ, control LP parasite populations died after 3 days without the occurrence of spontaneous resistance, no survivors. In contrast TbIEL harboring parasites took an average of 5 days to die and clearly recovered growth by day 6 back to 10,000 or more parasites. By day 9 BENZ treated populations (both No Dox and +Dox) reached a million cells per milliliter and were harvested by centrifugation and saved as both cell pellets for DNA and live cell stabilities. In contrast, NIF treated LP control took 4 days to die, where TbIEL parasites largely plateaued with their lowest cell viability under 100,000 cell/mL at Day 4, after which they recovered growth to 1 million per milliliter by Day 7 when they were isolated in the same manner described above for BENZ. FEX TbIEL screening resulted in LP death between 4 and 5 days. Uninduced flasks similarly resulted in no detectable parasites at 4 and 5 days in two replicates. Induced parasites (+Dox/+FEX) were near the limit of detection (10,000 cell/mL) between Day 4 and 5. After Day 5 all replicates of uninduced and induced FEX treated TbIEL parasites recovered and survivor populations were isolated on Day 8. Figure 1 shows the average of all three replicates from each screening condition (Left panel) as well as each individual biological replicate (Right Panel). The fact that survivors emerged from both induced and uninduced IEL parasites is largely associated with the leakiness of the overexpression constructs in *T. brucei*, which has been widely reported^23^. Threshold effects of gene expression may have specific resistance outcomes in each drug.

### A Novel Pulldown Enrichment of TbIEL DNAs

The TbIEL forward genetic screening tool utilized here has been previously published as TbGOF^22^. Each ORF was cloned using the gateway system and thus has *attB1* targeting sequences that were used previously in customized Illumina NGS library preparation followed by customized NGS sequencing using a custom oligo containing the *attB1* signature on the Illumina flow cell. While this was previously accomplished using a custom sequencing approach it resulted in a challenging bottleneck that increased costs and reduced overall experimental efficiency. The central challenge was that while the diploid genome has two endogenous copies of each ORF, experimentally we sought to only sequence the exogenously introduced DNA harboring the *attB1* sequence. Toward this end we developed an updated protocol that utilizes two significant steps: 1) pulldown of TbIEL specific DNAs using a modified Illumina library preparation protocol with a biotinylated-*attB1* specific oligo, followed by streptavidin binding, and magnetic bead isolation of IEL bait DNAs and 2) isolated DNAs were then used as the template for subsequent NSG library PCR that includes all the elements required for standard Illumina sequencing. In addition, the custom TbIEL NGS library preparation includes in the introduction of a scrambled (shown as SC in FIG. 2A & listed in SUP. 1 – OLIGOs Used) DNA sequence upstream from the *attB1* site to randomize the first fluorophore sequenced from each read (an important technical issue on Illumina sequencers) (FIG. 2A).

**FIG. 2.**
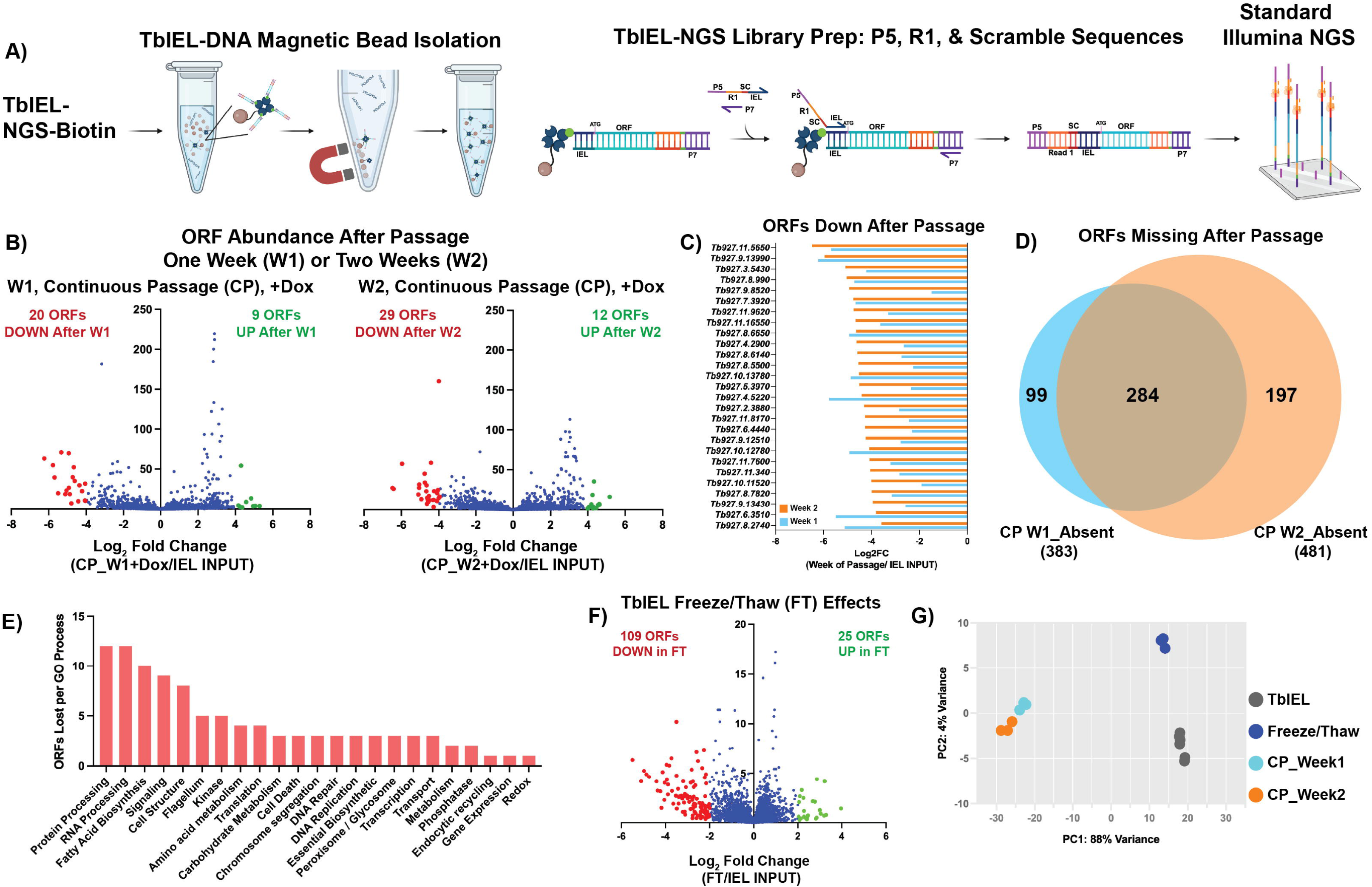
TbIEL NGS Method and Library Assessments. A) Updated NGS of TbIEL using Biotin-based pulldown method. A1) TbIEL sequencing libraries generated using biotinylated oligo, A2) Binding to streptavidin magnetic beads and library isolation and cleanup, A3) TbIEL-NGS Library generation using bead bound TbIEL as template (includes addition of P5, Read 1, and scrambled DNA sequence), and A4) Standard Illumina Sequencing of TbIEL-pulldown enrichment libraries. B) TbIEL Continuous Passage (CP) for one week (CPW1) or two weeks (CPW2), identification of genes that were less abundant (DOWN) or more abundant (UP) after passage based on a fold change of -4>log_2_>4 and -log_10_>4 of the DESeq2 adjusted pvalue (y-axis). C) The ORFs that were DOWN after CPW1 (light blue) or CPW2 (orange) compared based on their loss. D) ORFs that were Absent (zero reads in one or more replicates) after CPW1 or CPW2 shown as a Venn Diagram. E) Putative functional categories of Absent ORFs from CP data. F) ORFs that were DOWN or UP following Freeze/Thaw (F/T) based on a fold change of -2>log_2_>2 and -log_10_>1.3 of the DESeq2 adjusted p-value (y-axis). G) Principal component analysis comparing Source TbIEL with F/T and CP data.

### Effects of library passage and freeze/thaw on TbIEL

The updated TbIEL pulldown method was assessed prior to nitroaromatic drug analysis based on two potential factors that may affect library dynamics: 1) Continuous Passage (CP) over 1 and 2 weeks of library maintenance and 2) Freeze Thaw (F/T) of TbIEL. Immediately following TbIEL generation (transfection of LP with TbORFeome), 100,000 cells/mL were seeded in 100 mL flasks in biological triplicates (with or without doxycycline to induce ORF expression) and passed continually for 7 or 12 days, resulting in TbIEL Continuous Passage Week 1 (CPW1) and Continuous Passage Week 2 (CPW2), respectively. The ORFs that are lost or gained during passage are an important consideration for two reasons: 1) TbIEL forward genetic screens required about 1 week to isolate survivors, therefore stochastic variation in ORF abundance is an important comparison for genetic screens, and 2) ORFs that are lost or decreased upon overexpression are likely toxic. This toxic set of ORFs may represent important biology associated with parasite death. Triplicate biological replicates of TbIEL INPUT control were isolated alongside CPW1 & CPW2, DNA was extracted, and prepared for NGS using the updated TbIEL pulldown enrichment method. NGS reads from DNA were then evaluated using the TbIEL GitHub (https://github.com/Franck-Dumetz/TbIEL), which is a bioinformatic pipeline for TbIEL hit calling that proceeds through the following steps: 1) quality trimming of FASTQ files to remove adapter sequences, 2) alignment to the reference genome (TREU927 Version 68) using Bowtie, 3) sorting of BAM files for unique alignments, 4) trimming of the genome annotation file to only count reads aligned to first 100 bp of CDS, 5) gene quantification using SeqMonk, and 6) differential representation analysis using DESeq2 (modified function from standard expression analysis). Based on this analysis CPW1 resulted in 4276 analyzable ORFs (defined as countable reads for all replicates, no zeros) and CPW2 included 3950 ORFs (SUP. 3 & SUP. 4). Using DESeq2 selection criteria log_2_FC greater than 4 or less than -4 and -log_10_(pAdj) greater than 2, CPW1+Dox resulted in 20 ORFs whose abundance was decreased (DOWN) and 9 ORFs that were increased (UP, FIG. 2B). For CPW2 these numbers increased to 29 ORFs DOWN and 12 UP (FIG. 2B). Generally, the genes that were DOWN in CPW1 were lower in CPW2, representing the continued loss of parasites expressing these putative toxic ORFs (FIG. 2C). In addition to DOWN ORFs, we evaluated ORFs that were lost (ABSENT, defined as zero reads for 1 or more replicate) from TbIEL populations. This resulted in 383 ORFs that were ABSENT from CPW1 and 481 from CPW2, the majority (284) of those ORFs were the same, and an additional loss of 197 ORFs from CPW2 (FIG. 2D, SUP. 4, & 5). We also observed instances of ORFs that were down in CPW1 samples that were then ABSENT from CPW2, further supporting the trend that genes whose overexpression is toxic are progressively lost from the TbIEL parasite populations. The ABSENT ORFs following CP are largely associated with essential biological processes such as protein and nucleic acid processing, fatty acid biosynthesis, and carbohydrate metabolism (FIG. 2E). Additional notable features included, cell cytoskeletal and flagellar structural features, chromosome segregation, and essential biosynthetic processes required for trypanosome survival. ORFs whose expression promoted survival, while rare, are an important consideration in comparison with survival-based screens to avoid potential false positives, which will be considered in subsequent results sections.

We then evaluated the stability of TbIEL after freezing and subsequent thawing of the parasite library itself. Previously we had observed a loss of over 2000 ORFs following freezing, which presented a potential technical limitation in our ability to utilize stored stabilities of TbIEL^22^. Here we compared the representation of ORFs in the TbIEL immediately following library generation compared to TbIEL that was stored at -80°C for approximately 2 years (TbIEL generated in 2024 and thawed in 2026). This analysis resulted in an analyzable set of 4673 ORFs present in both source TbIEL and following freeze thaw (FT). Comparison of source TbIEL with FT showed using log_2_FC cutoff of 2 resulted in a decrease in 109 ORFs and an increase in 25 ORFs (FIG. F). More importantly, 999 ORFs were ABSENT from FT (SUP. 6) resulting in just under 1000 ORFs being lost from 2 years of freezer storage. Principle component analyses (PCA) comparing source TbIEL to FT showed a 4% variance between them in comparison with an 88% variance between TbIEL and CP experiments (FIG. 2G).

### Benznidazole Survival Implicates Mitochondrial Redox and DNA Repair

Survivors arising from BENZ TbIEL screening (FIG. 3A) were then isolated from three biological replicates. DNA was extracted from replicates of source TbIEL and BENZ+Dox to identify ORFs whose abundance significantly increased in survivor populations. DNA from all replicates was prepared as shown in Figure 2, using Illumina NGS library preparation in conjunction with TbIEL-pulldown, TbIEL-specific NGS library preparation (FIG. 2A), and followed by standard Illumina sequencing. The returned reads were evaluated using the TbIEL GitHub (https://github.com/Franck-Dumetz/TbIEL) for read normalization, genome alignment, and DESeq2 statistical analyses. The GITHub generated DESeq2 output file (BENZ_all-normalized-DESeq2 -output) containing 8475 *T. brucei* genes (TREU927 Version 68), which was utilized to identify the set of analyzable genes; defined by no zeros in any replicate of source TbIEL or BENZ survivor populations. The analyzable set of ORFs for BENZ included 2772 genes (SUP. 7), with 1765 ORFs missing from all data sets, an additional 1667 that were absent from BENZ+Dox specifically, and 156 ORFs that were missing from the TbIEL that were present in BENZ+Dox survivors.

**FIG. 3.**
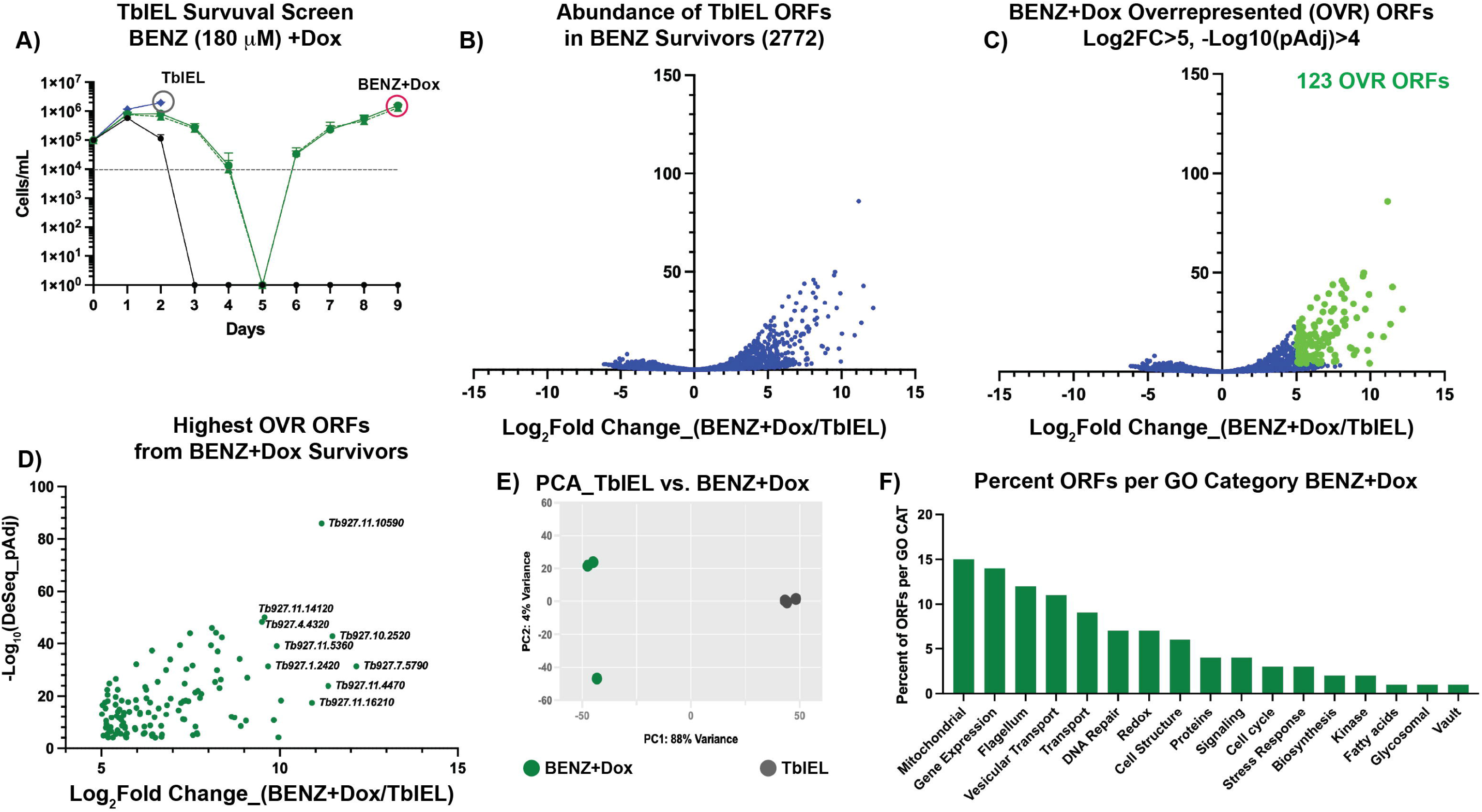
Benznidazole TbIEL Survivor Screen Outcomes. A) Isolation of BENZ (180 μM) survivors from TbIEL survival in biological triplicate. B) TbIEL NGS analysis of BENZ survivors. C) Identification of TbIEL ORFs overrepresented (OVR) in BENZ survivors. D) Evaluation of highest OVR significance ORFs from BENZ TbIEL screening. E) PCA analysis of BENZ survivors in comparison source TbIEL. F) GO category analysis of BENZ survival ORFs by percent per category (note* based on adjusted total with genes of unknown function and false positives removed, total = 102 ORFs).

The set of 2772 analyzable ORFs from BENZ+Dox TbIEL screening was then evaluated for the statistical significances from DESeq2 normalized data based on the magnitude change in the number of reads in BENZ+Dox replicates over TbIEL replicates using the log_2_ Fold-Change (log_2_FC_BENZ+Dox/TbIEL) compared with the -log_10_ of the DESeq2 adjusted p-value (-log_10_pAdj) (FIG. 3B). To identify genes that promote survival during BENZ treatment in vitro, overrepresented ORFs (OVR) were defined with log_2_FC greater than or equal (≥) to 5 or less than or equal (≤) to -5 with a -log_10_(pAdj) ≥ 4. This stringent statistical criteria for OVR hit calling was based on our interpretation of the negative values between 0 and -5 log_2_FC (ORFs that lost abundance) function as our false positive rate. Based on these stringent statistical thresholds, we identified 123 OVR ORFs arising from BENZ+Dox survivor populations (FIG. 3C). Notably, the most highly OVR ORFs included a protein disulfide isomerase (*Tb927.7.5790*, log_2_FC=12), GST C-terminal domain containing protein (*Tb927.11.10590*, log_2_FC =11), and a PrimPol-like (*Tb927.10.2520*, PPL2) translesion polymerase. Each of these OVR ORFs may be associated with mitigating different types of redox or ROS induced stress (FIG. 3D). Among the genes with the highest significance included *Tb927.2.6130 (*log_2_FC =8), a putative ABC transporter previously linked to natural BENZ resistance in *T. cruzi*. Principle component analysis showed that the BENZ+Dox survivors were distinct from source TbIEL (88% variance) where replicates were similar to one another (4% variance, FIG. 3E).

Gene Ontology (GO) terms (exported from tritrypdb.org) were evaluated to identify putative functional categories of BENZ OVR ORFs (FIG.3F). Most significantly, increased mitochondrial function and redox proteins (many of which have predicted mitochondrial localization) represented the largest combined category. Other notable impacts included both flagellar and vesicular trafficking functions, which could be associated with managing damaged proteins. Induced expression of proteins associated with gene expression (transcription, post-transcriptional translation and others) comprised a significant number of genes. However, it remains unclear if this is a specific effect of BENZ survival or a type of expression artifact from these studies that results in downstream effects. DNA repair was not specifically among the largest categories but included notable proteins including the PPL2 (Prim-Pol protein2, *Tb927.10.2520*), KU80 (*Tb927.6.1760*), and RAD23 (*Tb927.6.4650*). The effects of BENZ treatment on DNA break formation have been previously reported leaving the intriguing possibility that overexpression of DNA break repair proteins could promote survival during BENZ treatment.

*(*A note about No Dox Survivors: the survivors isolated from the uninduced No Dox Condition were analyzed for BENZ and all other genetic screens herein using the same pipeline. For sake of space, they will not be discussed here. In summary, they had similar results as Dox induced survivors and appear to arise from the previously reported leakiness of gene expression)*.

### Nifurtimox Survival Implicates Vesicular Trafficking and the Flagellum

Survivors arising from NIF+Dox TbIEL screening were isolated, NGS sequenced, and analyzed as described above for BENZ. One potentially noteworthy difference between BENZ and NIF genetic screening was that NIF treated TbIEL parasites never went below the level of countable detection on a hemocytometer (FIG. 4A). Thus, the bottleneck enforced by drug selection might have been less stringent. Nonetheless, in comparison with parental parasites (LP, black line FIG. 4A) TbIEL NIF treated parasites survived where LP died. The complete GITHub generated DESeq2 output file (NIF_all-normalized-DESeq2 -output) containing 8475 *T. brucei* genes was utilized to identify the set of analyzable genes; defined by no zeros in any replicate of source TbIEL or NIF survivor populations. The analyzable set of ORFs from NIF+Dox included 2814 genes (FIG. 4B & SUP. 8). Total ORFs missing from all data sets was 3860 (TbIEL_NIF+DOX_MISSING) with an additional 1505 missing from NIF+Dox, that were present in the TbIEL, and 277 missing from TbIEL that were present in NIF+Dox.

**FIG. 4.**
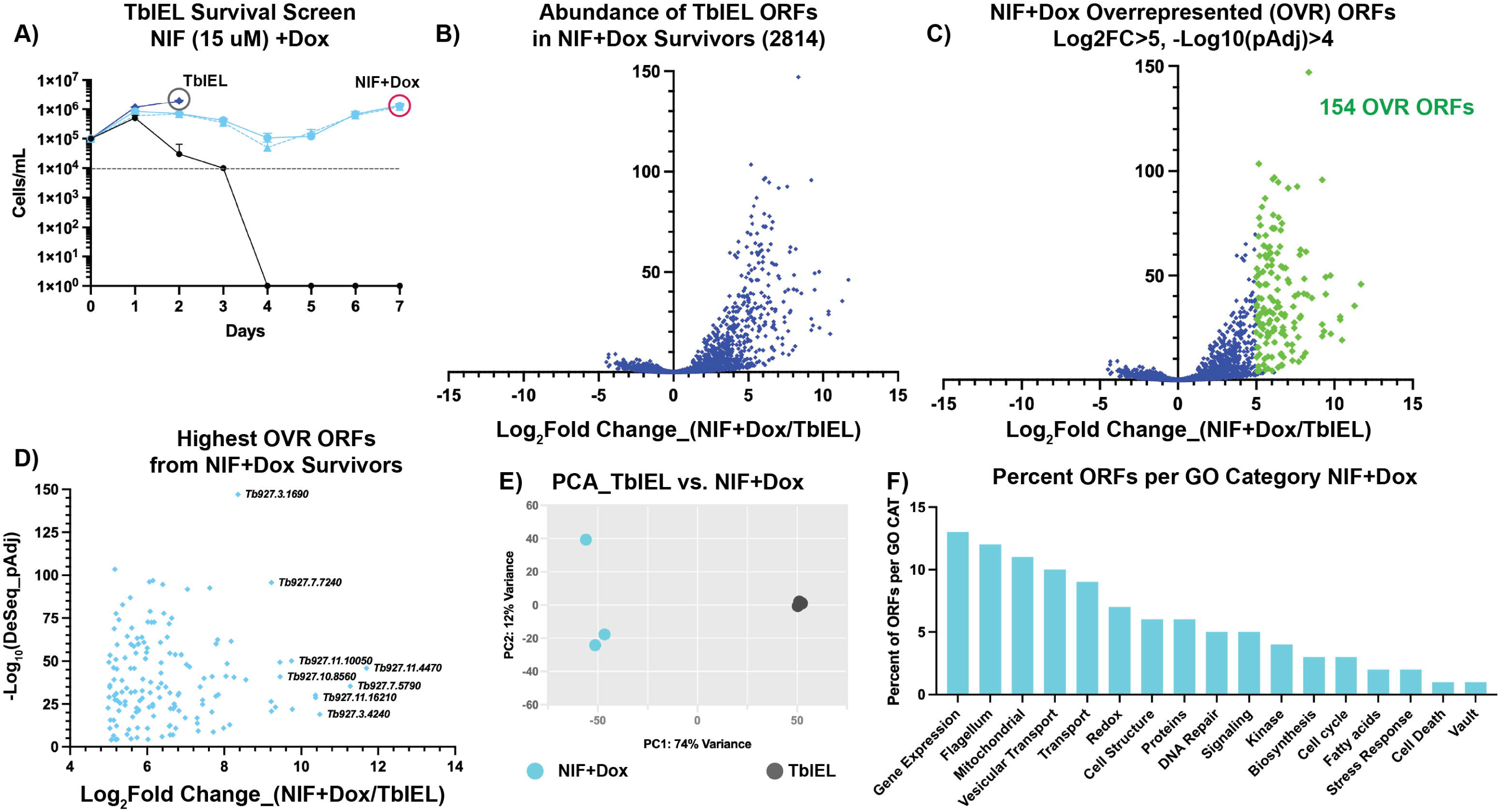
Nifurtimox TbIEL Survivor Screen Outcomes. A) Isolation of NIF (15 μM) survivors from TbIEL survival in biological triplicate. B) TbIEL NGS analysis of NIF+Dox survivors. C) Identification of TbIEL OVR ORFs from NIF survivors. D) Evaluation of highest OVR significance ORFs from NIF TbIEL screening. E) PCA analysis of NIF survivors in comparison source TbIEL. F) GO category analysis of NIF survival ORFs by percent per category (note* based on adjusted total with genes of unknown function and false positives removed, total = 125 ORFs).

The set of 2814 analyzable ORFs from NIF+Dox TbIEL screening was then evaluated for the based on the same statistical thresholds established for BENZ. Application of the established statistical criteria (-5≥log_2_FC≥5 and -log_10_(pAdj)≥4) resulted in the identification of 154 statistically significant OVR ORFs associated with NIF survival in vitro (FIG. 4C). The most significantly OVR in NIF screening included a novel kinase (*Tb927.11.4470*), a component of the mitochondrial ATP synthase (*Tb927.3.1690*), a flagellar protein (*Tb927.7.7240*), and the putative protein disulfide isomerase (*Tb927.7.5790*) that was found among the top OVR hits in BENZ (FIG. 4D). PCA showed that the NIF+Dox survivors were distinct from source TbIEL (74% variance) where replicates were similar to one another (12% variance, FIG. 4E).

Analysis of GO terms by category for NIF OVR ORFs highlighted effects of genes localized to the mitochondrion and flagellum while highlighting proteins associated with vesicular transport. Gene expression was the most significantly represented GO category. However, in addition to our previous concern regarding direct and indirect effects, the term Gene Expression is a broad category including each stage of this process.

### Fexinidazole Screening Identifies a Predominant Glutathione S-transferase-like Protein

Survivors arising from FEX+Dox TbIEL screening were isolated, NGS sequenced, and analyzed as described above for BENZ & NIF. The analyzable set of ORFs from FEX+Dox included 1948 genes (FIG. 5B & SUP. 9). Total ORFs Missing from all data sets was 4033 (TbIEL_FEX+DOX_MISSING) with an additional 2350 absent from FEX+Dox, that were present in TbIEL, and 146 absent from TbIEL that were present in FEX+Dox. The set of 1948 analyzable ORFs from FEX+Dox TbIEL screening was then evaluated for the statistical significances from DESeq2 normalized data based on the magnitude change in the number of reads in FEX+Dox replicates over TbIEL replicates using the log_2_ Fold-Change (log_2_FC_FEX+Dox/TbIEL) compared with the -log_10_ of the DESeq2 adjusted p-value (-log_10_pAdj) (FIG. 4B). Application of the established statistical criteria (-5≥log_2_FC≥5 and -log_10_(pAdj)≥4) resulted in the identification of 42 statistically significant OVR ORFs associated with FEX survival in vitro (FIG. 5C).

**FIG. 5.**
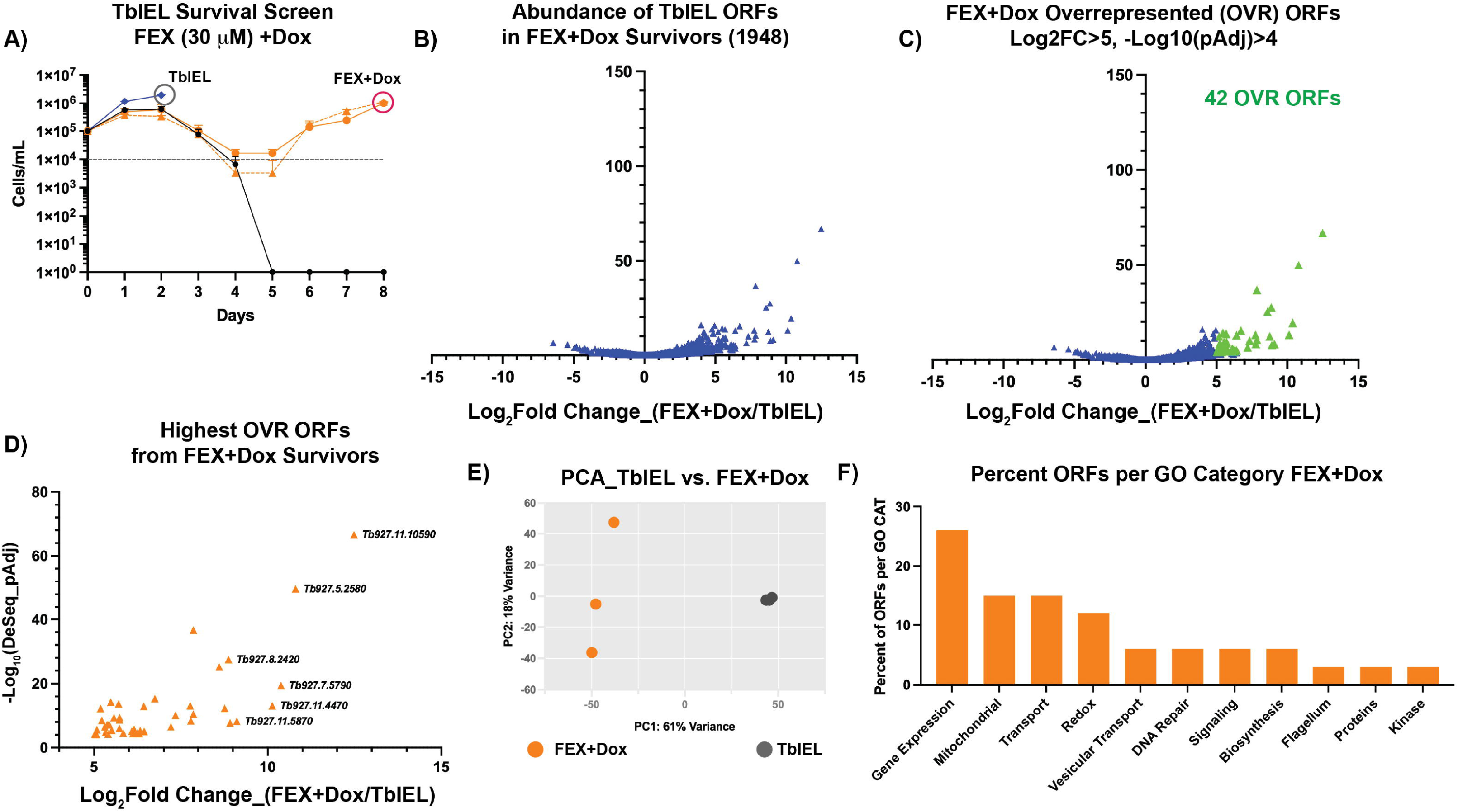
Fexinidazole TbIEL Survivor Screen Outcomes. A) Isolation of FEX (30 μM) survivors from TbIEL survival in biological triplicate. B) TbIEL NGS analysis of FEX survivors. C) Identification of TbIEL OVR ORFs from FEX survivors. D) Evaluation of highest OVR significance ORFs from FEX TbIEL screening. E) PCA analysis of FEX survivors in comparison source TbIEL. F) GO category analysis of FEX survival ORFs by percent per category (note* based on adjusted total with genes of unknown function and false positives removed, total = 32 ORFs).

The most significantly OVR FEX screening arose from *Tb927.11.10590*, annotated as GST C-terminal domain containing protein with predicted mitochondrial localization. Other notable FEX hits included mitochondrially localized hypothetical protein of unknown function (*Tb927.5.2580*) and the putative protein disulfide isomerase that was significant in both BENZ and NIF (*Tb927.7.5790*) (FIG. 5D). It is notable that the FEX TbIEL screen resulted in significantly fewer OVR ORFs (42) than BENZ (123) or NIF (154). This could be the result of a more stringent drug treatment resulting in higher levels of death, though this is not likely based on the associated kill curves (FIG. 1). Alternatively, this could result from the predominance of *Tb927.11.10590*, whose replicate average number of normalized reads was approximately 3 million reads, which accounted for more than 60% of reads returned from the entire set of 1948 analyzable genes. Thus, the predominance of one highly impactful ORF may decrease the complexity of analyzable ORFs arising from FEX screening.

Similar to BENZ and NIF screening, PCA showed that the FEX+Dox survivors were distinct from source TbIEL (61% variance) where replicates were similar to one another (18% variance, FIG. 5E). Analysis of GO terms by category for FEX OVR ORFs highlighted effects on Gene Expression, the mitochondrion, and redox. Notably, an alternative category termed Transport was implicated with predicted functions including metals such as magnesium and copper, peptides, and putative intraflagellar transport proteins.

### Comparative Analysis of Nitroaromatic Survival Genes

The resulting lists of OVR ORFs from TbIEL screening of BENZ+Dox 123 genes, NIF+Dox 154 genes, and FEX+Dox 42 genes were evaluated in comparison with one another. Collectively, the Nitrodrug survival promoting ORFs comprise an inclusive set of 187 genes associated with the following possible outcomes for each drug (SUP. 10): significantly OVR (FIG. 6A – yellow to red), enriched but did not meet our statistical thresholds, not overrepresented (less than 5, pale yellow to white) or underrepresented (less than 0, blue), or gene Not Present (NP) within that data set (FIG. 5A, NP in grey). Hierarchical clustering was used to generate heat maps to visualize the relationships between the genes that promoted survival in each Nitrodrug treatment. This resulted in the formation of a cluster of genes that were significantly OVR in all three Nitrodrugs (Top of FIG. 6A). Additional clusters included: OVR in BENZ and NIF, but low or NP for FEX (Bottom of FIG. 6A); a large cluster that was generally OVR in BENZ and NIF where FEX was more modestly OVR or not at all; and a cluster that was present in NIF but largely NP or low in BENZ and FEX (FIG. 6A).

**FIG. 6.**
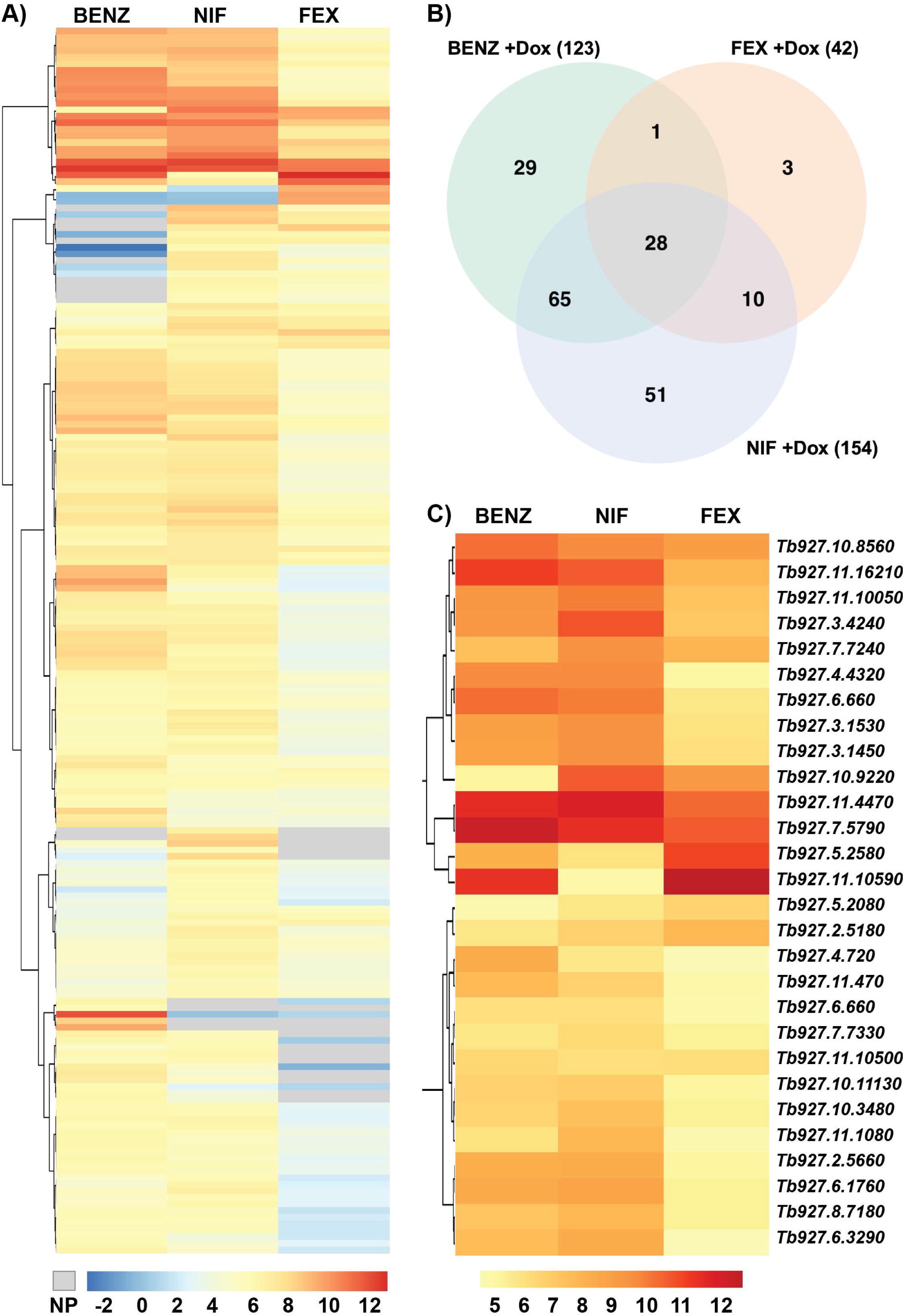
Nitroaromatic drug survival is promoted by a common set of genes. A) Hierarchical cluster-based heat mapping derived from the complete set of 187 Nitrodrug survival genes. For the inclusive set of all Nitrodrug survival genes identified in TbIEL genetic screens heat maps were derived from hierarchical clustering based in Ward’s minimum variance using Euclidean distance calculations for the log2FC range from -2 to +13, with ORFs that were not present (NP) in a given screen indicated in GREY. B) Venn Diagram illustrating the sets of shared genes among BENZ, NIF, and FEX TbIEL screens, with a shared set of 28 significantly OVR ORFs among all three screens. C) Hierarchical cluster-based heat map of the shared set of Nitrodrug survival ORFs, with a range from log2FC 5 to 13 and TRUE927 gene designations shown.

A Venn Diagram representing the Nitrodrug survival genes and their relationship with each drug displayed similar sets to those observed by hierarchical clustering. Of the 123 BENX+Dox OVR ORFs only 29 were unique to BENZ, while 65 were shared between NIF and BENZ, and 28 genes shared among all 3 drugs (FIG. 6B). NIF, being the largest set with 154 OVR genes, also had the most that were unique only to NIF with 51 genes. With the smallest number of OVR genes, FEX genes were predominantly shared with 28 common to all Nitrodrugs, 10 with NIF, only 1 unique to BENZ, and only 3 genes unique to FEX survival. A simple conclusion that could be drawn from these data is that perhaps there is little that is chemically or mechanistically unique to how FEX kills *T. brucei*. However, a different story may emerge when evaluating the magnitude of these outcomes.

Hierarchical clustering was used to generate a heat map of the shared set of 28 Nitrodrug survival genes. This illustrated a cluster of the highly OVR shared ORFs (Top FIG. 6C), a cluster of the most impactful OVR that was lower in one or more Nitrodrugs (Middle), and a cluster that was significant to all drugs but of lower magnitude (Bottom). The highest shared OVR ORF among all three nitro drugs was *Tb927.7.5790*, an unstudied protein disulfide isomerase. This was followed closely by an unstudied serine/threonine-protein kinase that was identified in the procyclic form mitoproteome (*Tb927.11.4470*). The most highly OVR gene in any data set was *Tb927.11.10590*, the putative GST-like protein, in FEX (log_2_FC=12.5). This putative mitochondrial protein was also highly OVR in BENZ survivors (log_2_FC=11.2) and was present, but more modest, in NIF (log_2_FC=5.3). The top cluster of shared effects highlighted a putative small GTPase (*Tb927.10.8560*), associated with vesicular transport and autophagosome formation in other organisms, and a flagellar cAMP response protein (CARP1, *Tb927.11.16210).* Notably, while the translesion polymerase PPL2 was one of the highest OVR genes in BENZ, it was not associated with survival in NIF and FEX (log_2_FC of -0.4 and 0.4, respectively). Similarly, the top 5 OVR genes from FEX included a putative acyltransferase (*Tb927.11.5870*) with nuclear localization that was not identified in BENZ or NIF survivors. Careful evaluation of the shared and unique Nitrodrug survival genes identified here can enable deeper understanding of each drugs mechanism of action and how they differ from one another.

### Nitroaromatic survival genes and their putative functions

The group of 187 genes were then evaluated based on their associated GO terms (exported from tritrypdb.org: GO Components, GO Processes, and GO Functions), genes with known functions, and additional supporting data when available. This resulted in a set of Simple GO Terms and more detailed GO Terms for additional analyses (SUP. 10). For instance, a Simple GO Term is Gene Expression, and a more detailed would be Gene Expression, Transcription. *T. brucei* has a complex life cycle whose transitions are associated with major structural and metabolic shifts. In the gut of its insect vector (the tsetse) the parasites are in the procyclic form (PCF), where the mitochondrial respiration drives ATP production, then upon entry into their mammalian hosts they become long slender bloodstream form (BSF), which uses glucose to drive glycolysis^24^. The studies herein were conducted in BSF parasites, yet much of the publicly available localization data was obtained in PCF (tritrypdb.org & tryptag.org). While our analysis of localization sought to consider the full set of available data resources, the localizations reported herein will need to be confirmed in BSF parasites. Out of the 187 Nitrodrug associated genes, 33 or 18% did not have sufficient information for GO category assignment. For the purpose of the percent GO Term analysis in Figure 7A, these 33 genes were removed.

**FIG. 7.**
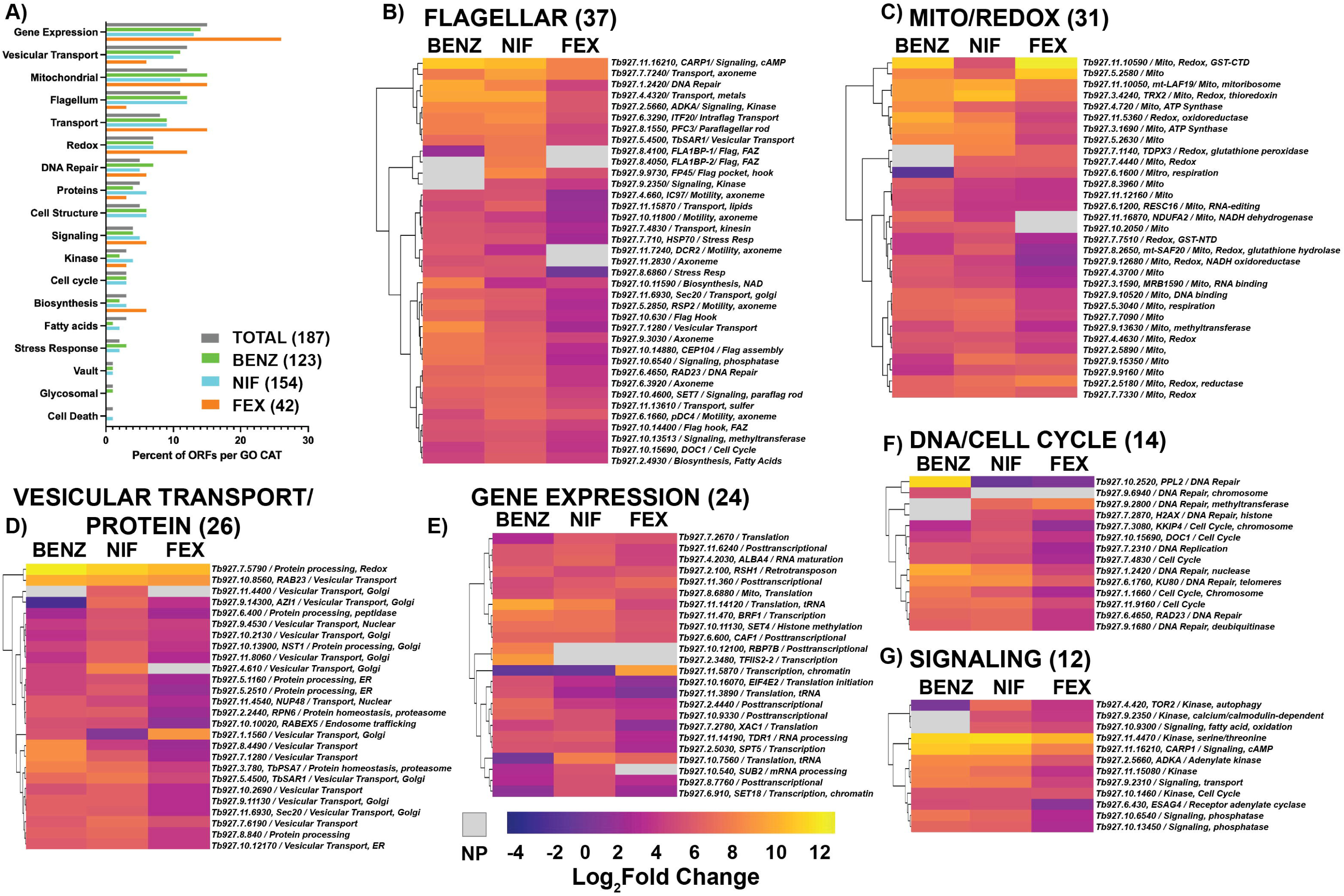
Putative biological functions associated with nitrodrug survival. A) Percent of genes identified for each nitrodrug per GO category. From the total 187 genes identified in all screens, percent of genes per GO category is shown in grey. The GO category percent identified from BENZ (Green), NIF (Blue), and FEX (Orange) are plotted as a bar graph in comparison with the percent of Total from each. B – G) Heat mapping based on hierarchical clustering depicts the log_2_FC, from -4 (Dark Blue) to +12 (Yellow) for each major GO functional category identified, including subcellular localization (Flagellar or Mitochondrial, MITO). Because of the nature of the TbIEL, genes that were missing from a data set are shown as Not Present (NP, grey). All clusters are based on the same algorithms and color scale. Plots show the log_2_FC associated color, the Gene ID number, gene name where applicable, associated GO terms, putative function, or localization.

We identified 18 GO Categories (GO Cat) associated with Nitrodrug survival, with the highest numbers in Gene Expression, Vesicular Transport and Protein Processing, the Mitochondrion and Redox biology, the Flagellum, Signaling and Kinases, and DNA Damage and Cell Cycle (FIG. 7A). Additional significant GO Cats with fewer genes included Biosynthetic Pathways, Fatty Acid Metabolism, Stress Response, a Major Vault Protein, the Glycosome, and Cell Death. Figure 7A uses a graphical depiction of the percent of genes in each category from their respective drug screens in comparison with the Total from each GO Cat in grey. It is important to note that the number of genes identified in FEX is significantly smaller than other screens, which can cause the percent to appear inflated when graphed in this manner (FIG. 7A – Orange bars).

To further evaluate putative biological functions associated with Nitrodrug survival, GO Cats were grouped and evaluated by hierarchical clustering based on their log_2_FC. The Flagellum and putative flagellar proteins emerged as a major functional category. If all proteins with any putative flagellar association were combined this would result in 56 of the Nitrodrug OVR genes, or 30%. A more careful analysis of this localization category to focus on clear localizations and flagellar biological functions resulted in 37 Nitrodrug OVR genes associated with the flagellum (FIG. 7B). The most highly OVR Flagellar Cat genes were associated with Signaling, including cAMP Reporter protein (CARP1) & adenylate kinase (ADKA), and Transport, including proteins associated with Intraflagellar Transport (IFT20) and a putative metal transporter (*Tb927.4.4320*). A number of putative proteins associated motility and general flagellar integrity were also identified.

While the mitochondrion and redox were initially in separate GO Cats, for the purpose of this clustering visualization they were combined as the majority of Redox were also Mitochondrial (more than 60%). Thus, the 31 representatives of MITO/REDOX shown in Figure 7C include proteins with putative mitochondrial localization, as well as those with redox categorization and their intersection. The top cluster of the MITO/REDOX diagram illustrates some of the most significantly OVR among all Nitrodrug screening, including: *Tb927.11.10590*, the most significant hit from both FEX and BENZ screening, *Tb927.5.2580*, a mitochondrially localized hypothetical protein, *Tb927.11.10050*, an assembly factor of mitoribosomes, and a number of oxidases and reductases with both established and unknown roles in the organelle. In addition, two subunits of the ATP synthetase were OVR in all screens, which is notable because BSF *T. brucei* does not rely on the mitochondrion for energy and instead uses ATP synthetase to maintain membrane potential^25^. This might suggest that Nitrodrugs compromise mitochondrial membrane potential (ΔΨ) and this effect might be mitigated by overexpression ATP synthetase proteins. To summarize this categorization, it appears that Nitrodrug survival can be promoted by mitigating redox stress in the mitochondrion of the parasite.

The combined GO Cat of Vesicular Transport and Protein Processing (or protein stress) comprised the next most significant gene set with 26 members (FIG. 7D), two of which are among the most significant in all Nitrodrug screens: *Tb927.7.5790*, a putative protein disulfide isomerase, and *Tb927.10.8560*, a putative RAB23 like small GTPase with the basal body localization. This combined GO Cat of Vesicular transport proteins and protein processing functions in the golgi and ER strongly suggest that pathways that manage damaged proteins promote survival during Nitrodrug treatment.

Gene Expression is inherently a combined category associated with all stages of the complex process from transcript initiation through the completion of translation. Notably, some of the highest OVR genes in this GO Cat were not present in all drug screens (FIG. 7E). The transcriptional regulator TFIIS2-2 (*Tb927.2.3480*) and RBP7B (*Tb927.10.12100*) posttranscriptional regulator were only found in BENZ. Whereas a potential transcriptional chromatin regulator (*Tb927.11.5870*, PHD finger/ GNAT domain protein 5) was highly OVR in FEX and not present in the other screens. Thus, while gene expression appeared to be a significant GO Cat, it was less consistent and less significant among all drugs than other GO Cats described herein.

Specific and notable differences between Nitrodrugs continue to emerge with consideration of DNA Repair and Cell Cycle GO Cats (FIG. 7F). Most notably among all screens is the PrimPol-Like Protein 2 (PPL2, *Tb927.10.2520*) specific OVR in BENZ screening, while not being OVR in NIF or FEX. The effects of Nitrodrugs on cell cycle and DNA damage formation have been reported previously ^15^ with BENZ being specifically associated with nucleotide excision repair (NER) ^26,27^. All three drugs appear to interface with DNA break repair and cell cycle proteins, including KU80 (*Tb927.6.1760*), RAD23 (putative, *Tb927.6.4650*), and a putative BRCC36-like deubiquitinase (*Tb927.9.1680*) associated with the BRC1/BRC2 complex in other organisms. Many of these protein functions remain poorly or only partially understood in trypanosomatids. Signaling as a GO Cat showed the unified OVR of a specific serine/threonine kinase (*Tb927.11.4470*) among all drugs as well as the CARP1 and ADKA genes described based on their flagellar association above (FIG. 7G). Highlighting the fact that drawing lines between biological functions is not always possible or precise. Specific kinases associated with autophagy, calcium signaling, fatty acid oxidation, and cell cycle were also identified along with phosphatases, and the ESAG4 receptor adenylate cyclase (*Tb927.6.430*).

### Pathways of Glyoxal Stress Management Identified in Nitrodrug Survival Screens

Reactive species produced by Nitrodrug activation, and glyoxal in particular, are predicted to damage guanosine. Glyoxal, arising from BENZ activation, via glyoxal-guanosine adducts and more generally, results in the formation of 8-oxo-7,8-dihydroguanosine (8-oxo-G)^14^. The rate-limiting enzyme of de novo guanine nucleotide biosynthesis (Inosine-5’-monophosphate dehydrogenase, IMPD, *Tb927.5.2080*) was significantly OVR in all Nitrodrugs (log2FC BENZ = 5.2, NIF = 6.1, and FEX = 6.7). Increased guanine formation may replenish the pool of dGTP, or other guanine derived biomolecules, to mitigate damage done by Nitrodrugs. Notably, *T. brucei* lacks one enzyme of the standard glyoxalase system, which in most organisms manages glyoxal stress in two biochemical steps between GLO1 and GLO2 enzymes; rendering *T. brucei* more sensitive to glyoxal than related kinetoplastida parasites^28^. Our data identified GLO2 (hydroxyacylglutathione hydrolase, *Tb927.8.2650*) present in all 3 Nitrodrug screens but was only identified as significant in NIF (log_2_FC = 5.8). It had been previously proposed that two putative aldo-keto reductases (AKR) in the *T. brucei* genome could support *T. brucei’s* metabolism of methylglyoxal^28^, but their functions were not demonstrated. Our Data identified both *Tb927.2.5180* (Aldo-keto reductase family 1 member) and *Tb927.11.5360* (NADP-dependent oxidoreductase domain-containing protein) as Nitrodrug survival promoting (Bottom of FIG. 8), with *Tb927.2.5180* having mitochondrial localization and *Tb927.11.5360* in the cytosol, potentially managing glyoxal stress in each cellular compartment. In contrast to GLO2, the two AKRs were OVR in all 3 Nitrodrug screens. The data from these screens have therefore identified a putative pathway required for the management of glyoxal stress in *T. brucei* with implications for drug resistance and the chemical outcomes of NTR activation of Nitrodrugs. These preliminary findings will require nuanced biochemical and functional validation.

**FIG. 8.**
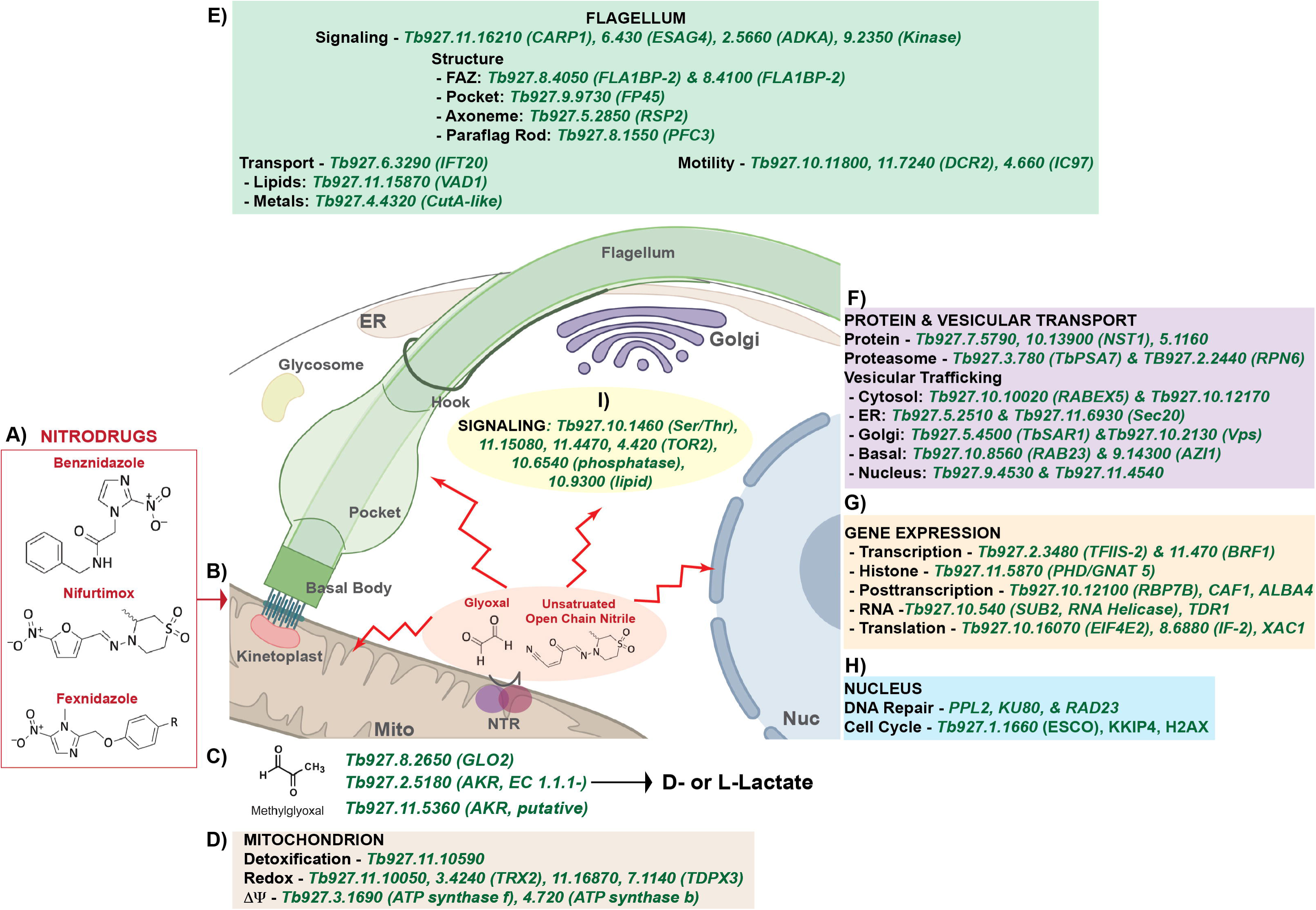
Nitrodrug survival pathways in the context of a cellular model. A) Nitrodrugs enter the cell and are activated into toxic forms by mitochondrial NTR. B) Reactive glyoxal and open chain nitriles are damaging agents for biomolecules. C) Bottom – Identification of genes encoding methylglyoxal detoxifying enzymes. D-I) Diverse genes and pathways identified that promote Nitrodrug survival. D) Mitochondrial stress management included the ATP synthase, known redox proteins, and a novel GST-like enzyme. E) Flagellar proteins implicated signaling, structural integrity, transport, and motility. F) Managing damaged proteins included proteasomal and vesicular transport in the ER and Golgi. G) Gene expression highlighted specific proteins at each stage of the process, from transcription initiation to translation regulation. H) Nuclear proteins highlighted DNA break repair and cell cycle associated proteins. I) Signaling proteins associated with survival included specific kinases, phosphatases, and a lipid associated transmembrane protein in the ER.

## DISCUSSION

Current anti-trypanosomal nitroaromatic drug therapies include Nifurtimox (a 5-nitrofuran), Benznidazole (a 2-nitroimidzole), and Fexinidazole (a 2-substituted-5-nitroimidazole). While chemically related and broadly referred to here as Nitrodrugs, their precise chemistry and prodrug activation were predicted to have alternative cytotoxic and trypanocidal consequences. The consequences of NTR activation of BENZ and NIF had previously been determined to result in toxic glyoxal and open chain nitriles, respectively^11,12^. Yet, their impacts on parasite cell biology had not been thoroughly delineated. NTR activation of FEX has not been analyzed, and FEX is unique in that (as the only nitroaromatic drug administered orally) it is subject to host metabolism resulting in the formation of sulfoxide and sulfone forms^2^. Specific cytotoxic outcomes have reported for BENZ formation of DNA damage that results in recruitment of enzymes associated with NER^27^, and FEX demonstrated increased formation of reactive oxygen species (ROS) as well as a specific decrease in DNA synthesis^15^. Thus, while anti-parasitic nitroaromatic drugs are chemically related, their products are also sufficiently chemically diverse that it was unclear to what extent their effects would have commonalities.

An interesting aspect of the data presented here is that we are reporting genes whose overexpression promoted survival during drug treatment. This is a multifactorial readout with numerous possible implications, including the following: 1) saturation of drug by target overexpression, 2) expression of an upstream regulator of a survival promoting pathway, 3) expression of transporter or pathway that reduces intracellular toxicity, 4) expression of proteins that detoxify toxic compounds, 5) expression of proteins that mitigate biomolecule damage resulting from drug treatment. In fact, it does appear that all of these potential survival promoting outcomes (and possibly more) are all represented in the data herein. Thus, these data provide a unique opportunity not only to identify novel drug targets and putative drug resistance proteins, but also as a gateway for elucidation of new functional biology in parasites whose evolutionary divergence have many gaps in understanding. We are likely observing the full range of survival promoting outcomes from direct detoxification to increased export. Only future functional biology investigations and validation can confirm the nature of the survival functions reported here.

TbIEL drug survival screens raise a key consideration; to what extent is survival during drug treatment associated with a general stress response as opposed to traditional drug resistance (i.e. uptake, processing, or drug target modification). To evaluate this consideration, we can look to two associated data sources. Herein we report the outcomes of 1-2 weeks of continuous TbIEL passage. Presumably over those two weeks ORFs that have toxic impacts on the cell will decrease or be lost from the population (FIG. 2 CPW1&W2 DOWN or ABSENT) and ORFs that confer a survival advantage will be enriched. Of the combined 16 ORFs identified as UP following CPW1 and CPW2, none were shared with Nitrodrug OVR identified genes. Therefore, the genes identified in drug screening are not simply associated with survival during the duration of the genetic screen itself. Melarsoprol (MEL) is an arsenical drug that interfaces directly with trypanosome redox biology by binding and inactivating the parasites primary thiol carrier (trypanothione)^29^. Previous TbIEL screening of MEL identified 57 survival genes^22^, only 3 of which were also identified in the Nitrodrug screening reported here. Namely, a putative heat shock protein (HSP70, *Tb927.7.710*), the gene expression activator XAC1 (*Tb927.7.2780*), and a putative ring finger domain containing protein predicted to act as an E3 ubiquitin ligase (*Tb927.7.6190*) associated with managing damaged proteins. Thus, while a small subset of proteins may represent a general drug induced stress response, worthy of investigation, the vast majority of the genes identified here appear specific to Nitrodrug survival.

Focusing in on the top 10 OVR genes shared among BENZ, NIF, and FEX highlights what appear to be the primary pathways of survival in Nitrodrugs. Annotated as a putative protein disulfide isomerase, *Tb927.7.5790*, was the most OVR gene among all screens (BENZ = 12, NIF = 11, and FEX = 10). While it is easy to presume, based on this predicted functional annotation, that the Tb927.7.5790 protein functions to remove disulfides bonds from damaged proteins in ER, this small protein (135 amino acids) primarily consists of thioredoxin_like superfamily domain and, based on proteomics, has been found on the cell surface the mitochondrion, and on the flagellum. Further, *Tb927.7.5790* is highly enriched in BSF transcripts and RITseq studies showed that its knockdown results in a loss of fitness in all *T. brucei* lifecycle stages ^30^. This raises the possibility that Tb927.7.5790 may have a critical function in cellular redox during lifecycle stage transitions. The most OVR signaling protein was the serine/threonine protein kinase Tb927.11.4470 (log2FC BENZ = 11, NIF = 12, and FEX = 10). Only the first 130 amino acids of this large (1089 aa) protein are associated with its annotation as a Fu or Fused-like kinase based on its similarity regulators of hedgehog signaling in other organisms. Thus, the regulatory role of this putative kinase in trypanosomes is unclear and why its expression has a significant impact on Nitrodrug survival remains to be elucidated.

In FEX screening, *Tb927.11.10590*, was by far the most OVR gene (log_2_FC = 12.5) identified and was similarly high in BENZ (log_2_FC = 11.2) and significant, but less so, in NIF (log_2_FC = 5). Annotated as a glutathione S-transferase (GST) C-terminal domain containing protein, *Tb927.11.10590*, is an atypical GST in that it is twice as long (600 AA) as canonical GSTs and does not appear to have a functional N-terminal domain. GST proteins catalyze the detoxification of toxic compounds via thiolation, where the N-terminal domain binds the thiol donor and the C-terminal domain binds the secondary substrate (compound being detoxified) and are usually defined based on their localization. It is intriguing to speculate that Tb927.11.10590 has a unique and critical role in Nitrodrug detoxification. It is also important to note the extensive representation of known and putative redox proteins that were identified in these data, with no less than 10 oxidoreductases and thioredoxin-like proteins identified.

One generally surprising feature of the data reported here was the preponderance of flagellar associated proteins. The highest OVR among all flagellar proteins was the cAMP response protein CARP1. Sensing of extracellular signals and the cascades that relay those signals intracellularly remain a major gap in our understanding of trypanosome biology. What has become clear is that the flagellum is a large sensory organelle and much of that sensing is coordinated through cAMP^31,32^. While the *T. brucei* genome harbors a number of CARPs the one identified here, CARP1, has been shown to bind cAMP^33^. Why CARP1 overexpression (likely in the flagellum) results in Nitrodrug survival remains to be determined. The protein may serve as a cAMP sink that indirectly alleviates stress associated cAMP spikes that might be induced by drug treatment. Alternatively, it might play a critical role in stress signaling that regulates on downstream pathways required for mitigating drug stress and promoting survival. The role of CARP1 and other putative functions described here will require extensive biological validation.

Another major category of Nitrodrug survival represented in the top 10 shared hits is vesicular trafficking, and specifically a RAB23-like putative small GTPase (*Tb927.10.8560,* log2FC BENZ = 10, NIF = 9.5, and FEX = 8.8). Related proteins function as a molecular switch cycling between the active GTP-bound form and inactive GMP state to regulate endocytic trafficking, with RAB23 having specific roles in ciliary cargo trafficking and autophagy. Therefore, this protein in *T. brucei* might promote Nitrodrug survival by managing damaged cargo in the flagellum and basal body, to which it has been localized. Vesicular trafficking and autophagy pathways in *T. brucei* are only partially characterized and their roles in drug resistance have not been well investigated. Analysis of the Nitrodrug survival genes identified here could deepen our understanding of these pathways.

Finally, a particularly important category of proteins that is not clearly illustrated in Figure 8 are those associated with metal transporters and metal stress. A small protein (116 AA) that has high conservation with CutA (*Tb927.4.4320*), which is associated with copper tolerance and metal ion binding in other organisms, was OVR in Nitrodrugs. Additional putative magnesium and cobalt transporter with ER localization in *T. brucei* was found to be significantly OVR. Purely hypothetically, these proteins may function to regulate metal homeostasis by sequestering and detoxifying toxic cargo through vesicular trafficking. The proteins identified here, many for the first time, provide exciting new understanding of how Nitrodrugs damage cells and how trypanosomatid proteins may manage and promote survival.

In summary, nitroaromatic drugs result in the formation reactive species that damage diverse biomolecules. Our data support a hypothetical model where nitroaromatic drug damage can be mitigated to promote parasite survival under the following conditions: 1) when the toxicity of the compounds is neutralized, as was the case for methylglyoxal by GLO2 and AKRs; 2) when resulting toxic products are detoxified or redox stress is managed, predicted for the GST-like protein and associated with numerous thioredoxins and oxidoreductases identified in our data; 3) through repair or removal of damaged biomolecules, associated with DNA repair, protein trafficking, guanosine biosynthesis, and fatty acid biosynthesis; 4) in association with regulatory signaling, including cAMP, where proteins were associated with the flagellum and intracellular compartments; and 5) in association with specific changes in gene expression. Notably, while gene expression was affected across all stages, transcription initiation through translation, it also highlighted specific proteins that may result in focused regulatory effects, such as the FEX specific PHD/GNAT protein (Tb927.11.5870) and the XAC1 translational regulator, which was common to all Nitrodrugs and melarsoprol ^22^. While many of these effects may appear too complex to delineate, relationships between the proteins identified here, drug resistance, and trypanosome functional biology will provide a new foundation for future experimentation and functional elucidation.

## METHODS

### Cell culture and drug treatments of *T. b. brucei*

#### Culture and drug treatments of *T. brucei*

Bloodstream form *T. brucei* (*Lister427*) single marker (SM) parasites were used in all untreated and drug treated experiments herein ^34^, which were conducted in HMI-9 media in vitro ^35^. Supplier provided anti-trypanosome drugs, benznidazole (Sigma-Aldrich, 419656), fexinidazole (SelleckChem, S2600), and nifurtimox (Sigma-Aldrich, N3415), as powders that were resuspended in their designated solvent and stored at -20°C prior to use. For experimental use each drug was diluted in HMI-9 to their final concentration as shown for each experiment.

#### Generating the TbIEL

The *T. brucei* ORFeome, consisting of ∼7000 size sorted pooled ORFs, was propagated in E. coli, isolated using PureLink HiPure Plasmid Maxiprep (Theromofisher K210017), and pooled equimolarly as described previously ^22^.

To transfect the *T. brucei* ORFeome into parasites, a Landing Pad (LP) cell line (REF) was derived from Single Marker (SM) to target a single rDNA spacer region for integration ^36^. Isolated LP parasites were doxycycline (2 μM) induced for 12-24 hours to activate ISCEI DNA break formation in the rDNA spacer and ISCEI digested equimolarly pooled *T. brucei* ORFeome was transfected using an AMAXA Nucleofector, as described ^22^. In brief, and published previously, to maintain ORFeome complexity four independent parasite transfections are pooled for recovery initially in a roller flask in blasticidin (BSD, 5 μg/mL Concentration) alongside Mock transfected control. Over 3 days parasites harboring incorporated ORFeome genes recover while Mock and untransfected parasites die. Following recovery, TbIEL parasites were isolated by centrifugation and stored as stabilities containing 10 million / vial for genetic screening, 50 million parasite cell pellets isolated for further analysis (TbIEL source gDNA), or put directly into genetic screening.

#### TbIEL Forward Genetic Screening

##### Continuous Passage Analysis

To determine the effect of ORF representation in the TbIEL over time (similar duration to genetic screening) TbIEL parasites were seeded in triplicate flasks at 100,000 mL in 100 mL for both No Dox and +Dox (2 μM) conditions, 6 initial flasks total. Each subsequent day, all flask was counted and passed back to 100,000/mL (usually having reached 1 million/mL). After 7 days of passage, pellets were isolated for CPW1 analysis, and the remainder continued with daily passage through day 12, which was then isolated as cell pellets for CPW2 analysis. Cell pellets were ultimately analyzed in comparison with TbIEL source (FIG. 2).

##### Freeze Thaw Analysis

After 2 years (2026) thawed TbIEL was compared to cell pellets from original transfected cell pellets of TbIEL from immediately following BSD selection (2024).

##### TbIEL-Nitroaromatic Drug Survival Screens

In this study all nitroaromatic drug screens were initiated immediately following TbIEL transfection and BSD selection. TbIEL parasites were seeded at 100,000 cells/mL in biological triplicates with and without Dox induction, with each screen resulting in 6 flasks, alongside LP drug treated control. TbIEL parasites are Dox induced for 12-24 hours before the screening to activate library gene expression.

Based on previously published work, the drug concentrations were selected that result in LP death between day 3 and 5 without the occurrence of spontaneous resistance. Thus, the BENZ screen was conducted at 180 μM, NIF at 15 μM, and FEX at 30 μM. During the course of screening, every 3 days parasite populations were harvested by centrifugation and resuspended in fresh HMI-9, and drug and/or Dox in keeping with their specific screening condition. Parasites were observed daily by microscopy and counted using a hemocytometer, which establishes the limit of detection at 10,000/mL. When TbIEL-associated survival occurs, parasites are grown to approximately 1 million cells per mL before harvesting. In some instances, additional flasks were split from the same conditions to isolate more cell pellets for analysis. TbIEL Nitrodrug survivors were isolated between day 7 and day 9 depending on the condition (see figure 1).

#### TbIEL Pull-Down Isolation and NGS

Genomic DNA was extracted from 50 million TbIEL parasites using the Qiagen DNeasy Blood & Tissue Kit (#69504), following manufacturer’s blood protocol and eluted using Life Technologies TE buffer (#12090015). Extracted gDNA was fragmented via sonication (Covaris) to 150-450 bp. NGS libraries were generated using the NEBNext UltraTM II DNA Library Prep Kit for Illumina (#E7645) with modifications to include pull-down isolation of TbIEL specific genes. Standard protocol was followed up to PCR enrichment of adaptor ligated library, where a custom biotinylated (BT-IEL) oligo (See SUP. 1) was used instead of the NEB Universal/i5 oligo. Final concentration of BT-IEL oligo in the reaction mix was 500 nM. NEBNext® Multiplex Oligos for Illumina® Set #1 and #2 (#E7335, #E7500, discontinued) were used for the index P7 primers.

Biotinylated TbIEL was purified using Dynabeads™ Streptavidin Magnetic Beads (#65605D). For every library sample, 10uL of beads was used. Beads were equilibrated and resuspended following manufacturer’s protocol with a modified 2X Binding and Wash buffer (10 mM Tris-HCl, pH 7.4, 1 mM EDTA, 0.5 M NaCl). Biotinylated DNA was then immobilized following manufacturer’s instructions, and beads were resuspended in 10 mM Tris-HCl, pH 7.4.

The library was then recovered from the beads and enriched through a second round of PCR. A primer cocktail (P5_R1_[1-6]_IEL-Full) was used to incorporate the P5 and Read 1 sequences, and a nucleotide heterogeneity spacer to the 5’ end, and a P7 oligo was used to amplify the 3’ end. See SUP. 1 for oligo sequences.

The final libraries were analyzed and quantified using Bioanalyzer, Qubit, and qPCR. qPCR was performed using the NEBNext® Library Quant Kit for Illumina® (#E7630) with additional primers (Read 1 Fw qPCR and IEL Fw qPCR). Libraries were pooled equimolarly based on Qubit concentrations. The pooled library was sequenced following standard Illumina procedure on the NextSeq 550 platform with single-read sequencing and 1% PhiX.

#### TbIEL Bioinformatic Approaches

##### Sequencing Read Processing

The GitHub TbIEL Pipeline was developed for read processing, which integrates Python, R and bash scripting. The forward reads are quality trimmed using trim-galore 2.3.0. Version 68 of the TREU927 genome annotation and genome files were filtered to remove chromosomes and genes not starting in Tb927 and remove lines with RNA that are not mRNA. The trimmed reads were aligned using Bowtie 2.5.5 to the filtered genome and the generated SAM files were parsed to BAM files with samtools (v1.10). Reads that map to the first 100 bp of each ORF are used to calculate differential abundance compared to the untreated library. The raw counts are analyzed with DESeq2.

##### OVR ORF Hit Calling

The TbIEL Pipeline generates a file that contains the normalized reads for each sample, log2FC value, adjusted p-value, and additional statistical values from DESeq2. This file is processed for hit calling by first removing unusable data, which includes genes that do not contain a value for the -log10(pAdj) and genes that contain zero reads in any replicate. The zero reads are used to determine what is missing from each sample group. The remaining list of analyzable genes was evaluated based on the criteria for statistical significance.

##### Bioinformatic Visualizations

Venn diagrams were created with R to represent overlapping gene lists that were overrepresented or absent in respective populations ^37^. Principal component analysis (PCA) was performed on count data that was variance-stabilized using the functions available in the DESeq2 package in R ^38^. Euclidean distances were calculated for the log_2_FC values and Ward’s minimum variance was performed for clustering. Heatmaps were generated based on hierarchal clustering (github.com/raivokolde/pheatmap).

## Supporting information

TABLE OF OLIGOS USED

CPW1_Present: All ORFs analyzed after one week of continuous TbIEL Passage

CPW2_Present: All ORFs analyzed after weeks of continuous TbIEL Passage

CPW1_Absent: ORFs missing from TbIEL after 1 week of passage

CPW2_Absent: ORFs missing from TbIEL after 2 weeks of passage

List of ORFs missing from TbIEL after Freeze/Thaw

List of all analyzable ORFs from BENZ+Dox TbIEL screening

List of all analyzable ORFs from NIF+Dox TbIEL screening

List of all analyzable ORFs from FEX+Dox TbIEL screening

List of all ORFs identified as OVR from TbIEL nitroaromatic screening with known or putative function

## SUPPLEMENTAL MATERIALS

**SUP. 1 – TABLE OF OLIGOS USED**

**SUP. 2 – CPW1_Present:** All ORFs analyzed after one week of continuous TbIEL Passage.

**SUP. 3 – CPW2_Present:** All ORFs analyzed after weeks of continuous TbIEL Passage.

**SUP. 4 – CPW1_Absent:** ORFs missing from TbIEL after 1 week of passage.

**SUP. 5 – CPW2_Absent:** ORFs missing from TbIEL after 2 weeks of passage.

**SUP. 6_FT_ABSENT:** List of ORFs missing from TbIEL after Freeze/Thaw.

**SUP. 7_BENZ+Dox_All**: List of all analyzable ORFs from BENZ+Dox TbIEL screening.

**SUP. 8_NIF+Dox_All:** List of all analyzable ORFs from NIF+Dox TbIEL screening.

**SUP. 9_FEX+Dox_All:** List of all analyzable ORFs from FEX+Dox TbIEL screening

**SUP. 10_NITRO_HITS_GO:** List of all ORFs identified as OVR from TbIEL nitroaromatic screening with known or putative functions.

## ACKNOWLEDGMENTS

Hovel-Miner lab would like to acknowledge many lab members present and passed who participated in these studies and method developments in a non-authorship role. We would also like to thank the Stony Brook Genomics Core, and specifically Hong W. Qin, for their support of this work. Above all we would like to thank our funders who made this work possible through the following NIH NIAID funded research projects: R01AI170769 & R21AI174051

## List of Abbreviations

HAT: Human African Trypanosomiasis
NTR: Nitroreductase
ROS: Reactive Oxygen Species
TbIEL: *Trypanosoma brucei* inducible expression library
GO: Gene Ontology
BENZ: Benznidazole
NIF: Nifurtimox
FEX: Fexinidazole
DOX: Doxycycline
CP: Continuous Passage
F/T: Freeze Thaw
OVR: Overrepresented
PCF: Procyclic Form
BSF: Bloodstream Form

