## Supplementary material for "Forward genetic analysis of anti-trypanosomal nitroaromatic drugs reveals novel genes and pathways of survival": TABLE OF OLIGOS USED

| **Primer Name** | **Sequence** |
| --- | --- |
| BT-IEL | 5’-(BT)-GGGACAAGTTTGTACAAAAAAGCAGGCTATG-3’ |
| P7 | 5’-CAAGCAGAAGACGGCATACGAGAT-3’ |
| P5_R1_IEL-Full | 5’-AATGATACGGCGACCACCGAGATCTACACACACTCTTTCCCTACACGACGCTCTTCCGATCTCTACAAGTTTGTACAAAAAAGCAGGCTATG-3’ |
| P5_R1_2_IEL-Full | 5’-AATGATACGGCGACCACCGAGATCTACACACACTCTTTCCCTACACGACGCTCTTCCGATCTACACAAGTTTGTACAAAAAAGCAGGCTATG-3’ |
| P5_R1_3_IEL-Full | 5’-AATGATACGGCGACCACCGAGATCTACACACACTCTTTCCCTACACGACGCTCTTCCGATCTTACACAAGTTTGTACAAAAAAGCAGGCTATG-3’ |
| P5_R1_4_IEL-Full | 5’-AATGATACGGCGACCACCGAGATCTACACACACTCTTTCCCTACACGACGCTCTTCCGATCTGTGTACAAGTTTGTACAAAAAAGCAGGCTATG-3’ |
| P5_R1_5_IEL-Full | 5’-AATGATACGGCGACCACCGAGATCTACACACACTCTTTCCCTACACGACGCTCTTCCGATCTCGTGTACAAGTTTGTACAAAAAAGCAGGCTATG-3’ |
| P5_R1_6_IEL-Full | 5’-AATGATACGGCGACCACCGAGATCTACACACACTCTTTCCCTACACGACGCTCTTCCGATCTACGTGTACAAGTTTGTACAAAAAAGCAGGCTATG-3’ |
| IEL Fw qPCR | 5’-GGGACAAGTTTGTACAAAAAAGCAGGCT-3’ |
| R1 Fw qPCR | 5’-ACACTCTTTCCCTACACGACGCTCTTCCGATCT-3’ |
