## Supplementary material for "Forward genetic analysis of anti-trypanosomal nitroaromatic drugs reveals novel genes and pathways of survival": CPW1_Present: All ORFs analyzed after one week of continuous TbIEL Passage

| GENE ID | CP_W1_R1_+ Dox | CP_W1_R2_+ Dox | CP_W1_R2_+ Dox | IEL_R1_2024 | IEL_R2_2024 | IEL_R3_2024 | Log2FC (CP/IEL) | -Log10 (Deseq_padj) |
|---|---|---|---|---|---|---|---|---|
| Tb927.1.1000 | 34.4672 | 16.8138 | 75.8496 | 36.1871 | 21.7035 | 30.1805 | 0.5211 | 0.2712 |
| Tb927.1.1010 | 157.5643 | 139.3144 | 170.6615 | 115.7192 | 129.2192 | 129.3450 | 0.3189 | 0.4837 |
| Tb927.1.1020 | 32.0052 | 16.8138 | 32.5070 | 31.0175 | 17.3628 | 18.9706 | 0.2686 | 0.1088 |
| Tb927.1.1030 | 76.3202 | 124.9025 | 127.3189 | 153.0993 | 140.9057 | 159.9566 | -0.4681 | 0.6945 |
| Tb927.1.1060 | 105.8635 | 120.0986 | 100.2298 | 94.6432 | 78.4665 | 72.8643 | 0.4087 | 0.5149 |
| Tb927.1.1080 | 49.2388 | 69.6572 | 70.4318 | 46.9240 | 35.3934 | 44.4084 | 0.5793 | 0.5628 |
| Tb927.1.1090 | 61.5486 | 55.2454 | 35.2159 | 68.7953 | 53.7579 | 68.5528 | -0.3236 | 0.2404 |
| Tb927.1.110 | 12.3097 | 4.8039 | 21.6713 | 34.1988 | 14.0238 | 29.7493 | -1.0205 | 0.4852 |
| Tb927.1.1100 | 49.2388 | 16.8138 | 18.9624 | 159.8596 | 129.8870 | 125.8958 | -2.2842 | 5.8441 |
| Tb927.1.1140 | 41.8530 | 38.4316 | 43.3426 | 39.3684 | 37.0629 | 48.2888 | -0.0126 | 0.0057 |
| Tb927.1.1150 | 285.5853 | 312.2563 | 330.4874 | 250.1285 | 357.2728 | 300.9426 | 0.0298 | 0.0289 |
| Tb927.1.1175 | 164.9501 | 160.9321 | 140.8635 | 177.7543 | 103.8428 | 159.0943 | 0.0855 | 0.0670 |
| Tb927.1.1220 | 187.1076 | 317.0603 | 357.5766 | 356.7016 | 347.9236 | 388.8972 | -0.3457 | 0.6124 |
| Tb927.1.1230 | 224.0367 | 314.6583 | 184.2061 | 269.6139 | 302.5132 | 276.3671 | -0.2275 | 0.3387 |
| Tb927.1.1240 | 61.5486 | 69.6572 | 89.3941 | 90.2690 | 103.5089 | 115.9793 | -0.4935 | 0.6019 |
| Tb927.1.1270 | 125.5590 | 187.3538 | 297.9805 | 212.7484 | 223.7129 | 250.0669 | -0.1727 | 0.1647 |
| Tb927.1.1300 | 24.6194 | 24.0197 | 18.9624 | 40.1637 | 40.4019 | 59.9298 | -1.0504 | 0.9409 |
| Tb927.1.1310 | 177.2598 | 132.1085 | 151.6992 | 187.6958 | 198.3365 | 213.4192 | -0.3788 | 0.6882 |
| Tb927.1.1330 | 108.3255 | 110.4907 | 154.4081 | 146.7368 | 135.8972 | 95.2841 | -0.0225 | 0.0143 |
| Tb927.1.1380 | 182.1837 | 110.4907 | 151.6992 | 357.4969 | 379.3102 | 361.3036 | -1.3070 | 7.5676 |
| Tb927.1.1400 | 36.9291 | 12.0099 | 35.2159 | 21.8713 | 17.3628 | 27.5936 | 0.3292 | 0.1367 |
| Tb927.1.1420 | 691.8057 | 626.9147 | 869.5612 | 496.6781 | 563.9568 | 516.5175 | 0.4700 | 2.1013 |
| Tb927.1.1500 | 278.1995 | 329.0701 | 335.9053 | 390.5027 | 406.0222 | 341.0395 | -0.2718 | 0.6379 |
| Tb927.1.1540 | 73.8583 | 129.7065 | 62.3050 | 144.3508 | 121.5395 | 160.3877 | -0.6743 | 0.9668 |
| Tb927.1.1550 | 228.9606 | 261.8149 | 306.1072 | 319.7191 | 262.7791 | 310.8590 | -0.1665 | 0.2598 |
| Tb927.1.1560 | 553.9370 | 446.7668 | 455.0975 | 507.4150 | 527.2278 | 517.3798 | -0.0918 | 0.1775 |
| Tb927.1.1580 | 140.3307 | 86.4710 | 151.6992 | 140.3742 | 102.5072 | 162.5435 | -0.1012 | 0.0734 |
| Tb927.1.1610 | 4.9239 | 45.6375 | 21.6713 | 22.2690 | 24.7086 | 12.9345 | 0.2715 | 0.0835 |
| Tb927.1.1620 | 51.7008 | 69.6572 | 56.8872 | 61.2397 | 23.7069 | 49.5822 | 0.4094 | 0.2617 |
| Tb927.1.1630 | 32.0052 | 24.0197 | 29.7980 | 25.8479 | 38.0646 | 40.5281 | -0.2848 | 0.1412 |
| Tb927.1.1650 | 14.7717 | 28.8237 | 24.3802 | 14.7134 | 12.6882 | 16.3837 | 0.6361 | 0.3195 |
| Tb927.1.1660 | 706.5774 | 480.3944 | 666.3927 | 296.6548 | 352.5982 | 322.0689 | 0.9306 | 5.9045 |
| Tb927.1.1680 | 145.2546 | 151.3242 | 325.0696 | 330.0583 | 298.8403 | 305.6852 | -0.5940 | 1.0153 |
| Tb927.1.1690 | 4.9239 | 57.6473 | 27.0891 | 13.1228 | 26.0442 | 45.7019 | 0.0831 | 0.0206 |
| Tb927.1.1700 | 433.3018 | 458.7766 | 533.6560 | 376.1870 | 474.4716 | 391.4841 | 0.1966 | 0.4184 |
| Tb927.1.1720 | 68.9344 | 91.2749 | 37.9248 | 11.9298 | 11.6865 | 11.2099 | 2.5131 | 5.3520 |
| Tb927.1.1730 | 46.7769 | 93.6769 | 35.2159 | 57.2631 | 65.7783 | 41.8215 | 0.0968 | 0.0439 |
| Tb927.1.1750 | 147.7165 | 96.0789 | 222.1309 | 160.2572 | 216.7010 | 161.6812 | -0.2153 | 0.1982 |
| Tb927.1.1760 | 105.8635 | 69.6572 | 176.0794 | 114.5263 | 124.2107 | 144.8664 | -0.1321 | 0.0922 |
| Tb927.1.1770 | 88.6299 | 122.5006 | 70.4318 | 376.5846 | 320.8777 | 349.6625 | -1.8874 | 12.4846 |
| Tb927.1.1790 | 704.1154 | 667.7482 | 652.8481 | 849.0054 | 877.1548 | 902.3966 | -0.3760 | 2.3672 |
| Tb927.1.1840 | 773.0498 | 646.1304 | 498.4401 | 773.4499 | 802.6951 | 730.7990 | -0.2647 | 0.7154 |
| Tb927.1.1890 | 1319.6010 | 1150.5445 | 1197.3398 | 977.8475 | 923.5668 | 1083.9107 | 0.2974 | 1.5612 |
| Tb927.1.1920 | 691.8057 | 607.6989 | 655.5571 | 1015.6252 | 1037.0928 | 1078.3058 | -0.6797 | 7.6567 |
| Tb927.1.1960 | 46.7769 | 57.6473 | 102.9387 | 47.7193 | 53.0901 | 63.3790 | 0.3306 | 0.2400 |
| Tb927.1.1980 | 100.9396 | 96.0789 | 140.8635 | 31.8129 | 38.0646 | 62.9479 | 1.3469 | 2.5653 |
| Tb927.1.1990 | 41.8530 | 9.6079 | 35.2159 | 10.7368 | 27.3798 | 31.4739 | 0.3126 | 0.1091 |
| Tb927.1.2000 | 100.9396 | 112.8927 | 81.2674 | 94.2456 | 193.9958 | 81.4873 | -0.3251 | 0.2507 |
| Tb927.1.2120 | 462.8451 | 420.3451 | 433.4262 | 342.7835 | 368.9593 | 445.8089 | 0.1864 | 0.3822 |
| Tb927.1.2200 | 430.8399 | 413.1392 | 444.2618 | 471.6255 | 441.7494 | 479.4386 | -0.1129 | 0.2381 |
| Tb927.1.2210 | 41.8530 | 40.8335 | 54.1783 | 39.7661 | 77.7987 | 28.4559 | -0.0992 | 0.0393 |
| Tb927.1.2230 | 253.5800 | 237.7952 | 184.2061 | 199.2280 | 167.2838 | 205.2273 | 0.2443 | 0.3772 |
| Tb927.1.2260 | 59.0866 | 93.6769 | 27.0891 | 47.3216 | 39.4002 | 52.1691 | 0.3815 | 0.2396 |
| Tb927.1.2320 | 238.8084 | 302.6485 | 243.8022 | 196.8420 | 219.0383 | 246.6177 | 0.2471 | 0.4282 |
| Tb927.1.2340 | 51.7008 | 33.6276 | 29.7980 | 75.1579 | 68.7834 | 70.2774 | -0.8919 | 1.0710 |
| Tb927.1.2360 | 46.7769 | 57.6473 | 29.7980 | 78.3391 | 74.1258 | 64.2413 | -0.6840 | 0.7148 |
| Tb927.1.2370 | 105.8635 | 45.6375 | 46.0515 | 152.3040 | 161.6075 | 144.4352 | -1.2108 | 2.4209 |
| Tb927.1.2380 | 39.3911 | 57.6473 | 29.7980 | 70.3859 | 69.4512 | 72.8643 | -0.7383 | 0.8008 |
| Tb927.1.2400 | 49.2388 | 55.2454 | 29.7980 | 74.3625 | 65.7783 | 66.8282 | -0.6167 | 0.6086 |
| Tb927.1.2420 | 487.4645 | 326.6682 | 262.7646 | 128.8420 | 191.3246 | 103.0448 | 1.3469 | 4.4570 |
| Tb927.1.2430 | 17.2336 | 4.8039 | 13.5446 | 15.5088 | 8.0136 | 10.3476 | 0.0680 | 0.0151 |
| Tb927.1.2450 | 17.2336 | 4.8039 | 13.5446 | 12.7251 | 8.6814 | 6.8984 | 0.3252 | 0.0865 |
| Tb927.1.2470 | 22.1575 | 2.4020 | 5.4178 | 14.3158 | 6.3441 | 7.7607 | 0.0818 | 0.0151 |
| Tb927.1.2510 | 9.8478 | 7.2059 | 8.1267 | 11.1345 | 4.6746 | 11.2099 | -0.0978 | 0.0197 |
| Tb927.1.2530 | 12.3097 | 26.4217 | 2.7089 | 10.7368 | 9.0153 | 7.3295 | 0.6262 | 0.1931 |
| Tb927.1.2550 | 32.0052 | 12.0099 | 8.1267 | 13.1228 | 8.6814 | 8.6230 | 0.7835 | 0.3097 |
| Tb927.1.2570 | 364.3674 | 321.8642 | 365.7033 | 262.4560 | 218.7044 | 220.3176 | 0.5840 | 2.2235 |

| | | | | | | | | |
|---|---|---|---|---|---|---|---|---|
| Tb927.1.2580 | 44.3150 | 84.0690 | 176.0794 | 281.5437 | 325.5523 | 263.8637 | -1.5252 | 3.6541 |
| Tb927.1.2600 | 462.8451 | 403.5313 | 403.6281 | 183.7192 | 220.0400 | 200.0535 | 1.0723 | 8.1342 |
| Tb927.1.2640 | 337.2861 | 240.1972 | 224.8398 | 380.9589 | 354.6016 | 267.3129 | -0.3209 | 0.5459 |
| Tb927.1.2710 | 73.8583 | 156.1282 | 146.2813 | 251.7192 | 249.0892 | 302.2360 | -1.0949 | 3.2272 |
| Tb927.1.2750 | 12.3097 | 43.2355 | 62.3050 | 64.0234 | 81.4716 | 112.9613 | -1.1404 | 1.1311 |
| Tb927.1.2760 | 27.0814 | 38.4316 | 29.7980 | 55.2748 | 31.7205 | 43.5461 | -0.4504 | 0.2815 |
| Tb927.1.2770 | 19.6955 | 31.2256 | 2.7089 | 40.1637 | 86.4800 | 56.0495 | -1.7510 | 1.5777 |
| Tb927.1.2780 | 51.7008 | 86.4710 | 78.5585 | 72.7719 | 86.1461 | 60.7921 | -0.0217 | 0.0123 |
| Tb927.1.280 | 9.8478 | 4.8039 | 10.8357 | 1.1930 | 0.6678 | 2.1557 | 2.6782 | 1.0355 |
| Tb927.1.2850 | 27.0814 | 7.2059 | 5.4178 | 21.0760 | 7.6797 | 22.4198 | -0.3567 | 0.0974 |
| Tb927.1.2880 | 39.3911 | 2.4020 | 8.1267 | 19.8830 | 11.0187 | 19.8329 | -0.0186 | 0.0043 |
| Tb927.1.2970 | 108.3255 | 216.1775 | 189.6239 | 171.3917 | 141.5735 | 196.6043 | 0.0133 | 0.0091 |
| Tb927.1.2985 | 88.6299 | 36.0296 | 75.8496 | 53.2865 | 49.4172 | 49.5822 | 0.3938 | 0.3010 |
| Tb927.1.2990 | 36.9291 | 91.2749 | 27.0891 | 39.7661 | 44.0748 | 43.9773 | 0.2884 | 0.1510 |
| Tb927.1.3010 | 248.6562 | 290.6386 | 400.9192 | 204.7952 | 204.3467 | 222.9045 | 0.5701 | 1.5503 |
| Tb927.1.3030 | 14.7717 | 9.6079 | 10.8357 | 12.3275 | 25.3764 | 6.4672 | -0.3312 | 0.0908 |
| Tb927.1.3040 | 174.7979 | 136.9124 | 97.5209 | 155.0876 | 138.9023 | 128.4827 | -0.0422 | 0.0291 |
| Tb927.1.305 | 167.4121 | 134.5104 | 94.8120 | 62.0351 | 80.8038 | 41.3904 | 1.1064 | 1.9653 |
| Tb927.1.3050 | 27.0814 | 12.0099 | 43.3426 | 26.2456 | 47.0799 | 28.4559 | -0.3165 | 0.1336 |
| Tb927.1.3130 | 189.5695 | 204.1676 | 159.8259 | 73.5672 | 157.9346 | 130.6384 | 0.6125 | 0.8846 |
| Tb927.1.3170 | 2156.6613 | 2132.9510 | 1980.2157 | 1918.7125 | 2089.5449 | 1976.8221 | 0.0675 | 0.2469 |
| Tb927.1.3200 | 164.9501 | 245.0011 | 241.0933 | 308.9823 | 309.1912 | 367.3397 | -0.5988 | 1.7180 |
| Tb927.1.3220 | 44.3150 | 62.4513 | 18.9624 | 8.7485 | 4.0068 | 17.2460 | 2.0810 | 1.8127 |
| Tb927.1.3230 | 103.4016 | 105.6868 | 102.9387 | 149.5204 | 131.8904 | 144.8664 | -0.4494 | 0.7341 |
| Tb927.1.3280 | 27.0814 | 84.0690 | 40.6337 | 69.5906 | 47.0799 | 72.0020 | -0.3081 | 0.1781 |
| Tb927.1.3290 | 66.4724 | 55.2454 | 40.6337 | 61.6374 | 43.0731 | 45.7019 | 0.1146 | 0.0610 |
| Tb927.1.3310 | 942.9238 | 984.8085 | 1143.1615 | 1662.6191 | 1733.6078 | 1542.2230 | -0.6872 | 8.6030 |
| Tb927.1.3320 | 182.1837 | 348.2859 | 362.9944 | 857.3563 | 889.5091 | 897.2228 | -1.5674 | 12.4369 |
| Tb927.1.3400 | 285.5853 | 451.5707 | 338.6142 | 469.6372 | 417.7086 | 450.9827 | -0.3134 | 0.7072 |
| Tb927.1.345 | 187.1076 | 170.5400 | 119.1922 | 50.9006 | 81.8055 | 47.4265 | 1.4036 | 3.6476 |
| Tb927.1.3560 | 32.0052 | 24.0197 | 48.7604 | 23.8596 | 14.3577 | 9.9164 | 1.1161 | 0.7975 |
| Tb927.1.3760 | 2.4619 | 2.4020 | 8.1267 | 1.1930 | 0.6678 | 1.7246 | 1.8538 | 0.4019 |
| Tb927.1.380 | 17.2336 | 7.2059 | 21.6713 | 6.3626 | 22.0374 | 11.2099 | 0.2079 | 0.0535 |
| Tb927.1.3810 | 27.0814 | 50.4414 | 197.7507 | 101.4035 | 38.0646 | 61.2233 | 0.4507 | 0.2113 |
| Tb927.1.3820 | 66.4724 | 86.4710 | 24.3802 | 88.2807 | 126.5480 | 87.9546 | -0.7636 | 0.7682 |
| Tb927.1.3830 | 467.7690 | 648.5324 | 801.8384 | 728.9119 | 784.3306 | 700.6185 | -0.2090 | 0.4224 |
| Tb927.1.3840 | 24.6194 | 45.6375 | 65.0139 | 57.6608 | 77.1309 | 84.9365 | -0.7068 | 0.6549 |
| Tb927.1.3850 | 1728.2834 | 1715.0079 | 1733.7046 | 1851.9055 | 1646.7938 | 1812.1228 | -0.0366 | 0.1016 |
| Tb927.1.3860 | 544.0892 | 530.8358 | 807.2562 | 621.9412 | 521.5515 | 607.9213 | 0.1016 | 0.1535 |
| Tb927.1.3910 | 88.6299 | 60.0493 | 108.3565 | 128.0467 | 163.6109 | 177.6337 | -0.8741 | 1.6808 |
| Tb927.1.3940 | 91.0919 | 45.6375 | 35.2159 | 156.6783 | 180.6398 | 213.4192 | -1.6731 | 4.5137 |
| Tb927.1.3950 | 51.7008 | 16.8138 | 35.2159 | 66.8070 | 45.4104 | 47.8576 | -0.6279 | 0.4447 |
| Tb927.1.40 | 315.1286 | 245.0011 | 300.6894 | 332.8419 | 332.5642 | 295.7688 | -0.1608 | 0.2755 |
| Tb927.1.400 | 86.1680 | 38.4316 | 46.0515 | 87.4853 | 75.4614 | 116.8416 | -0.7106 | 0.7482 |
| Tb927.1.4050 | 817.3648 | 879.1217 | 666.3927 | 569.4500 | 592.6721 | 571.2736 | 0.4488 | 2.4004 |
| Tb927.1.4100 | 1053.7112 | 1253.8293 | 1265.0626 | 1019.9995 | 954.6195 | 1056.7483 | 0.2368 | 1.0568 |
| Tb927.1.4160 | 7.3858 | 14.4118 | 13.5446 | 49.7076 | 64.1088 | 27.5936 | -2.0044 | 1.9319 |
| Tb927.1.420 | 4.9239 | 14.4118 | 5.4178 | 4.7719 | 2.3373 | 2.5869 | 1.3615 | 0.4136 |
| Tb927.1.4220 | 748.4304 | 634.1206 | 826.2186 | 606.0348 | 565.6263 | 651.4674 | 0.2756 | 0.9389 |
| Tb927.1.4340 | 546.5511 | 463.5806 | 612.2144 | 643.4149 | 638.4164 | 638.5329 | -0.2456 | 0.7722 |
| Tb927.1.4370 | 2.4619 | 4.8039 | 2.7089 | 0.7953 | 6.6780 | 1.2934 | 0.1804 | 0.0211 |
| Tb927.1.4380 | 246.1942 | 257.0110 | 200.4596 | 129.2397 | 164.6126 | 205.2273 | 0.4980 | 0.9504 |
| Tb927.1.4400 | 36.9291 | 40.8335 | 21.6713 | 124.8654 | 127.5497 | 115.5482 | -1.8778 | 5.0638 |
| Tb927.1.4450 | 32.0052 | 43.2355 | 35.2159 | 15.1111 | 21.0357 | 27.5936 | 0.7958 | 0.5772 |
| Tb927.1.4490 | 12.3097 | 19.2158 | 10.8357 | 19.8830 | 19.0323 | 13.3656 | -0.2989 | 0.0999 |
| Tb927.1.4520 | 105.8635 | 115.2947 | 297.9805 | 97.0292 | 86.4800 | 164.6992 | 0.5728 | 0.5269 |
| Tb927.1.4650 | 179.7218 | 177.7459 | 235.6755 | 70.3859 | 56.7630 | 94.4218 | 1.4214 | 4.9881 |
| Tb927.1.4690 | 214.1890 | 240.1972 | 181.4972 | 242.9706 | 211.3586 | 241.4439 | -0.1265 | 0.1651 |
| Tb927.1.4700 | 12.3097 | 40.8335 | 32.5070 | 79.5321 | 47.4138 | 65.9659 | -1.1710 | 1.1564 |
| Tb927.1.4710 | 103.4016 | 144.1183 | 108.3565 | 99.4152 | 69.1173 | 90.9726 | 0.4589 | 0.5818 |
| Tb927.1.4740 | 19.6955 | 91.2749 | 86.6852 | 44.5380 | 39.4002 | 23.7132 | 0.8737 | 0.6377 |
| Tb927.1.4780 | 147.7165 | 79.2651 | 16.2535 | 67.2046 | 59.7681 | 63.3790 | 0.3589 | 0.1802 |
| Tb927.1.4800 | 366.8294 | 297.8445 | 241.0933 | 318.9238 | 322.8811 | 360.4413 | -0.1431 | 0.2154 |
| Tb927.1.4830 | 3092.1993 | 2872.7584 | 3258.8229 | 2978.0804 | 2781.0514 | 3061.1640 | 0.0641 | 0.2411 |
| Tb927.1.4870 | 81.2441 | 69.6572 | 59.5961 | 9.5439 | 9.3492 | 12.9345 | 2.7318 | 7.5079 |
| Tb927.1.4910 | 96.0157 | 52.8434 | 65.0139 | 9.5439 | 9.3492 | 15.9525 | 2.6241 | 5.9902 |
| Tb927.1.4920 | 96.0157 | 76.8631 | 94.8120 | 46.5263 | 57.7647 | 75.0201 | 0.5779 | 0.6758 |
| Tb927.1.4970 | 36.9291 | 62.4513 | 54.1783 | 34.1988 | 50.7528 | 59.4987 | 0.0885 | 0.0407 |
| Tb927.1.5000 | 128.0210 | 117.6966 | 181.4972 | 269.2162 | 237.4028 | 291.4573 | -0.9064 | 2.9863 |
| Tb927.1.5030 | 795.2073 | 574.0713 | 842.4721 | 248.1402 | 287.4877 | 335.4346 | 1.3435 | 11.3421 |

| | | | | | | | | |
|---|---|---|---|---|---|---|---|---|
| Tb927.1.5150 | 214.1890 | 158.5301 | 127.3189 | 215.5321 | 216.7010 | 214.7126 | -0.3683 | 0.6172 |
| Tb927.1.5160 | 32.0052 | 31.2256 | 40.6337 | 62.0351 | 63.7749 | 46.9953 | -0.7394 | 0.7010 |
| Tb927.1.5250 | 17.2336 | 36.0296 | 51.4694 | 13.5205 | 12.0204 | 23.2821 | 1.0995 | 0.7559 |
| Tb927.1.5260 | 34.4672 | 38.4316 | 27.0891 | 38.1754 | 38.7324 | 28.4559 | -0.0729 | 0.0286 |
| Tb927.1.5330 | 2.4619 | 4.8039 | 8.1267 | 15.5088 | 29.7171 | 31.0428 | -2.3256 | 1.4176 |
| Tb927.1.540 | 14.7717 | 12.0099 | 48.7604 | 41.3567 | 26.7120 | 27.1624 | -0.3486 | 0.1381 |
| Tb927.1.560 | 406.2204 | 381.9135 | 463.2242 | 362.6665 | 348.9253 | 237.9947 | 0.3961 | 0.8953 |
| Tb927.1.610 | 297.8950 | 175.3439 | 284.4359 | 157.4736 | 240.7418 | 165.5615 | 0.4236 | 0.6340 |
| Tb927.1.630 | 19.6955 | 19.2158 | 18.9624 | 60.0468 | 59.4342 | 55.6183 | -1.5970 | 2.1636 |
| Tb927.1.650 | 206.8031 | 216.1775 | 279.0181 | 224.6783 | 151.2566 | 188.8436 | 0.3123 | 0.4751 |
| Tb927.1.670 | 71.3963 | 36.0296 | 102.9387 | 182.1286 | 157.9346 | 105.2006 | -1.0902 | 1.6619 |
| Tb927.1.70 | 7.3858 | 9.6079 | 2.7089 | 11.5322 | 11.6865 | 4.3115 | -0.4728 | 0.1086 |
| Tb927.1.700 | 201.8793 | 237.7952 | 241.0933 | 145.1461 | 230.3909 | 156.9385 | 0.3524 | 0.5293 |
| Tb927.1.720 | 61.5486 | 28.8237 | 35.2159 | 94.6432 | 130.2209 | 87.9546 | -1.3162 | 2.1635 |
| Tb927.1.730 | 132.9449 | 146.5203 | 167.9526 | 156.6783 | 139.5701 | 112.0990 | 0.1293 | 0.1244 |
| Tb927.1.740 | 888.7611 | 1095.2992 | 866.8523 | 838.6663 | 760.6237 | 858.8505 | 0.2155 | 0.7215 |
| Tb927.1.760 | 448.0735 | 329.0701 | 373.8301 | 365.4501 | 341.2456 | 328.1050 | 0.1533 | 0.2792 |
| Tb927.1.780 | 246.1942 | 391.5214 | 297.9805 | 238.9940 | 258.7723 | 264.2949 | 0.2974 | 0.5554 |
| Tb927.1.800 | 307.7428 | 223.3834 | 238.3844 | 184.1169 | 105.5123 | 190.5682 | 0.6823 | 1.3328 |
| Tb927.1.830 | 12.3097 | 38.4316 | 18.9624 | 5.5672 | 11.0187 | 13.7968 | 1.2027 | 0.6420 |
| Tb927.1.840 | 59.0866 | 81.6670 | 51.4694 | 94.2456 | 92.8241 | 117.2728 | -0.6573 | 0.8762 |
| Tb927.1.870 | 539.1653 | 499.6102 | 685.3551 | 525.3097 | 530.5668 | 548.8538 | 0.1010 | 0.1920 |
| Tb927.1.890 | 56.6247 | 115.2947 | 94.8120 | 53.6842 | 57.4308 | 61.6544 | 0.6269 | 0.7349 |
| Tb927.1.990 | 201.8793 | 141.7163 | 154.4081 | 97.8245 | 72.1224 | 55.1872 | 1.1451 | 2.7765 |
| Tb927.10.10020 | 2594.8870 | 2500.4527 | 2042.5208 | 2633.3087 | 2738.9800 | 2569.2220 | -0.1529 | 0.6391 |
| Tb927.10.10030 | 64.0105 | 36.0296 | 18.9624 | 61.6374 | 48.4155 | 35.3543 | -0.2830 | 0.1394 |
| Tb927.10.10050 | 34.4672 | 79.2651 | 5.4178 | 47.7193 | 34.3917 | 43.9773 | -0.0715 | 0.0207 |
| Tb927.10.10070 | 169.8740 | 144.1183 | 143.5724 | 106.9707 | 97.4987 | 97.4399 | 0.6007 | 1.2747 |
| Tb927.10.10090 | 246.1942 | 177.7459 | 138.1546 | 157.4736 | 212.0264 | 145.7287 | 0.1271 | 0.1129 |
| Tb927.10.10100 | 137.8688 | 40.8335 | 37.9248 | 67.6023 | 84.1427 | 63.3790 | 0.0126 | 0.0053 |
| Tb927.10.10120 | 145.2546 | 117.6966 | 157.1170 | 93.8479 | 117.8666 | 170.7353 | 0.1346 | 0.1064 |
| Tb927.10.10140 | 292.9711 | 271.4228 | 300.6894 | 446.9705 | 382.9831 | 476.4206 | -0.5949 | 2.4951 |
| Tb927.10.10150 | 71.3963 | 60.0493 | 86.6852 | 38.1754 | 32.0544 | 46.5642 | 0.9004 | 1.1977 |
| Tb927.10.10160 | 246.1942 | 293.0406 | 219.4220 | 249.7309 | 309.1912 | 290.5950 | -0.1611 | 0.2406 |
| Tb927.10.10170 | 140.3307 | 396.3254 | 371.1211 | 343.9764 | 291.1606 | 341.9018 | -0.1067 | 0.0828 |
| Tb927.10.10190 | 91.0919 | 4.8039 | 65.0139 | 61.6374 | 37.3968 | 50.4445 | 0.1040 | 0.0299 |
| Tb927.10.1020 | 118.1732 | 112.8927 | 100.2298 | 95.4386 | 146.5820 | 98.3022 | -0.0392 | 0.0241 |
| Tb927.10.10200 | 211.7270 | 252.2070 | 270.8913 | 32.6082 | 51.7545 | 34.9231 | 2.6170 | 18.5668 |
| Tb927.10.10270 | 22.1575 | 43.2355 | 51.4694 | 67.6023 | 64.1088 | 72.8643 | -0.8129 | 0.8495 |
| Tb927.10.10280 | 71.3963 | 57.6473 | 18.9624 | 3.9766 | 13.6899 | 14.6591 | 2.1988 | 2.1716 |
| Tb927.10.1030 | 93.5538 | 52.8434 | 83.9763 | 71.1813 | 71.1207 | 81.0562 | 0.0425 | 0.0230 |
| Tb927.10.10300 | 24.6194 | 64.8532 | 75.8496 | 49.3099 | 52.4223 | 51.3068 | 0.1070 | 0.0503 |
| Tb927.10.10330 | 9.8478 | 31.2256 | 21.6713 | 18.6900 | 12.3543 | 12.5033 | 0.5287 | 0.2177 |
| Tb927.10.10380 | 324.9764 | 285.8347 | 327.7785 | 346.7601 | 355.9372 | 382.8611 | -0.2108 | 0.4657 |
| Tb927.10.10390 | 366.8294 | 477.9924 | 642.0125 | 600.0699 | 683.1590 | 592.3999 | -0.3381 | 0.7893 |
| Tb927.10.1040 | 91.0919 | 86.4710 | 92.1031 | 84.7017 | 66.1122 | 79.7627 | 0.2265 | 0.2073 |
| Tb927.10.10400 | 24.6194 | 24.0197 | 35.2159 | 44.9357 | 34.7256 | 27.5936 | -0.3608 | 0.1929 |
| Tb927.10.10410 | 73.8583 | 105.6868 | 100.2298 | 94.2456 | 140.5718 | 76.3135 | -0.1557 | 0.1086 |
| Tb927.10.10440 | 19.6955 | 9.6079 | 27.0891 | 21.4737 | 26.7120 | 39.6658 | -0.6483 | 0.3264 |
| Tb927.10.10445 | 68.9344 | 180.1479 | 83.9763 | 144.7485 | 135.8972 | 116.8416 | -0.2512 | 0.1985 |
| Tb927.10.10460 | 2.4619 | 2.4020 | 2.7089 | 3.1813 | 5.6763 | 5.6049 | -0.9360 | 0.1750 |
| Tb927.10.10470 | 9.8478 | 9.6079 | 8.1267 | 3.9766 | 5.0085 | 5.6049 | 0.9213 | 0.2922 |
| Tb927.10.10490 | 2.4619 | 4.8039 | 5.4178 | 3.1813 | 5.3424 | 7.3295 | -0.3254 | 0.0560 |
| Tb927.10.1050 | 91.0919 | 52.8434 | 56.8872 | 105.7777 | 108.5174 | 86.6611 | -0.5827 | 0.6983 |
| Tb927.10.10500 | 2.4619 | 4.8039 | 2.7089 | 1.5906 | 3.6729 | 6.0361 | -0.1720 | 0.0226 |
| Tb927.10.10515 | 4.9239 | 2.4020 | 2.7089 | 2.3860 | 4.6746 | 7.3295 | -0.5158 | 0.0871 |
| Tb927.10.10550 | 4.9239 | 4.8039 | 2.7089 | 2.3860 | 5.0085 | 6.8984 | -0.1922 | 0.0283 |
| Tb927.10.10570 | 4.9239 | 2.4020 | 5.4178 | 3.5789 | 4.6746 | 3.4492 | 0.1136 | 0.0159 |
| Tb927.10.10580 | 4.9239 | 7.2059 | 10.8357 | 3.1813 | 3.6729 | 6.8984 | 0.7372 | 0.1879 |
| Tb927.10.10590 | 4.9239 | 2.4020 | 10.8357 | 2.3860 | 2.3373 | 2.5869 | 1.2998 | 0.3252 |
| Tb927.10.1060 | 81.2441 | 160.9321 | 56.8872 | 51.2982 | 81.4716 | 57.7741 | 0.6540 | 0.6160 |
| Tb927.10.10600 | 135.4068 | 151.3242 | 154.4081 | 82.3158 | 111.5225 | 69.8463 | 0.7395 | 1.3905 |
| Tb927.10.10610 | 113.2493 | 177.7459 | 208.5863 | 150.3157 | 94.8275 | 127.1892 | 0.4228 | 0.5217 |
| Tb927.10.10620 | 238.8084 | 146.5203 | 314.2340 | 331.2513 | 259.7740 | 294.9065 | -0.3448 | 0.4915 |
| Tb927.10.10630 | 140.3307 | 257.0110 | 230.2576 | 131.6257 | 143.9108 | 187.5502 | 0.4389 | 0.6416 |
| Tb927.10.10640 | 86.1680 | 91.2749 | 67.7228 | 139.1812 | 140.5718 | 115.9793 | -0.6876 | 1.2158 |
| Tb927.10.10650 | 29.5433 | 14.4118 | 27.0891 | 48.5146 | 31.3866 | 27.5936 | -0.6017 | 0.3462 |
| Tb927.10.10670 | 41.8530 | 12.0099 | 24.3802 | 48.5146 | 53.4240 | 62.0856 | -1.0689 | 0.9593 |
| Tb927.10.10690 | 61.5486 | 60.0493 | 75.8496 | 40.5614 | 58.0986 | 47.4265 | 0.4305 | 0.3828 |
| Tb927.10.1070 | 448.0735 | 444.3648 | 582.4164 | 413.5671 | 448.7613 | 475.9894 | 0.1378 | 0.2646 |

| | | | | | | | | |
|---|---|---|---|---|---|---|---|---|
| Tb927.10.10700 | 861.6797 | 939.1710 | 910.1949 | 981.0288 | 940.5957 | 886.4441 | -0.0508 | 0.1176 |
| Tb927.10.10720 | 310.2047 | 403.5313 | 295.2716 | 135.9999 | 101.8394 | 170.3042 | 1.3093 | 5.8282 |
| Tb927.10.10790 | 14.7717 | 7.2059 | 13.5446 | 3.1813 | 2.0034 | 3.0180 | 2.1168 | 1.0166 |
| Tb927.10.10800 | 76.3202 | 84.0690 | 32.5070 | 490.7132 | 459.4461 | 475.9894 | -2.8710 | 26.1262 |
| Tb927.10.10820 | 228.9606 | 148.9223 | 124.6100 | 158.2689 | 146.9159 | 119.8597 | 0.2435 | 0.2612 |
| Tb927.10.10830 | 4.9239 | 2.4020 | 2.7089 | 17.0994 | 5.3424 | 17.2460 | -1.9779 | 0.6979 |
| Tb927.10.10870 | 295.4331 | 199.3637 | 273.6003 | 338.4092 | 398.0086 | 298.7868 | -0.4323 | 0.9752 |
| Tb927.10.10880 | 152.6404 | 160.9321 | 227.5487 | 207.5788 | 167.9516 | 152.6270 | 0.0312 | 0.0232 |
| Tb927.10.10890 | 19.6955 | 26.4217 | 43.3426 | 27.4386 | 28.3815 | 25.0067 | 0.1381 | 0.0554 |
| Tb927.10.10900 | 36.9291 | 21.6177 | 35.2159 | 32.2105 | 33.7239 | 26.3001 | 0.0191 | 0.0073 |
| Tb927.10.10910 | 19.6955 | 45.6375 | 21.6713 | 26.2456 | 28.0476 | 22.8509 | 0.1786 | 0.0707 |
| Tb927.10.10920 | 34.4672 | 43.2355 | 27.0891 | 29.8245 | 27.7137 | 25.8690 | 0.3337 | 0.1880 |
| Tb927.10.10930 | 39.3911 | 24.0197 | 24.3802 | 30.6199 | 28.7154 | 33.1985 | -0.0731 | 0.0273 |
| Tb927.10.10940 | 22.1575 | 24.0197 | 29.7980 | 28.6316 | 29.3832 | 29.3182 | -0.2046 | 0.0911 |
| Tb927.10.10950 | 24.6194 | 28.8237 | 48.7604 | 32.6082 | 28.0476 | 22.8509 | 0.2837 | 0.1379 |
| Tb927.10.10960 | 22.1575 | 36.0296 | 35.2159 | 33.4035 | 26.7120 | 31.0428 | 0.0344 | 0.0133 |
| Tb927.10.10970 | 34.4672 | 52.8434 | 43.3426 | 28.6316 | 34.7256 | 27.1624 | 0.5287 | 0.3898 |
| Tb927.10.10980 | 27.0814 | 40.8335 | 37.9248 | 32.6082 | 27.3798 | 23.7132 | 0.3376 | 0.1882 |
| Tb927.10.11010 | 194.4934 | 194.5597 | 154.4081 | 244.9589 | 211.3586 | 243.1685 | -0.3607 | 0.7100 |
| Tb927.10.11020 | 115.7113 | 187.3538 | 143.5724 | 103.7894 | 107.1818 | 112.5301 | 0.4669 | 0.7345 |
| Tb927.10.11040 | 797.6692 | 617.3068 | 677.2284 | 537.2395 | 553.2720 | 525.5717 | 0.3723 | 1.6320 |
| Tb927.10.11050 | 214.1890 | 324.2662 | 279.0181 | 278.7601 | 262.4452 | 364.7528 | -0.1472 | 0.1859 |
| Tb927.10.11090 | 593.3280 | 441.9628 | 501.1490 | 396.0700 | 471.8004 | 529.8832 | 0.1366 | 0.2344 |
| Tb927.10.11100 | 17.2336 | 21.6177 | 18.9624 | 16.3041 | 20.7018 | 28.0247 | -0.1676 | 0.0582 |
| Tb927.10.11110 | 371.7533 | 369.9037 | 487.6044 | 385.7308 | 386.3221 | 378.5496 | 0.0924 | 0.1495 |
| Tb927.10.11120 | 135.4068 | 120.0986 | 170.6615 | 65.2163 | 100.1699 | 117.2728 | 0.5901 | 0.8254 |
| Tb927.10.11130 | 288.0472 | 213.7755 | 287.1448 | 258.4794 | 257.1028 | 260.4145 | 0.0219 | 0.0218 |
| Tb927.10.11150 | 120.6352 | 132.1085 | 62.3050 | 449.3565 | 424.3866 | 432.4433 | -2.0418 | 15.2170 |
| Tb927.10.11160 | 521.9317 | 369.9037 | 354.8677 | 349.1460 | 384.9865 | 352.2494 | 0.1996 | 0.3700 |
| Tb927.10.11180 | 54.1627 | 60.0493 | 40.6337 | 33.0058 | 25.0425 | 25.8690 | 0.8880 | 0.9257 |
| Tb927.10.11200 | 61.5486 | 67.2552 | 16.2535 | 36.5848 | 44.7426 | 44.8396 | 0.2099 | 0.0974 |
| Tb927.10.11230 | 982.3149 | 934.3671 | 910.1949 | 936.8884 | 887.1718 | 1064.9401 | -0.0305 | 0.0578 |
| Tb927.10.11240 | 115.7113 | 187.3538 | 132.7368 | 189.2865 | 190.9907 | 196.1732 | -0.4009 | 0.6619 |
| Tb927.10.11270 | 81.2441 | 67.2552 | 102.9387 | 173.3800 | 135.8972 | 170.7353 | -0.9373 | 2.1438 |
| Tb927.10.11330 | 268.3517 | 182.5499 | 162.5348 | 168.6081 | 228.3875 | 247.0489 | -0.0683 | 0.0578 |
| Tb927.10.11360 | 71.3963 | 110.4907 | 232.9666 | 101.0058 | 107.8496 | 108.6498 | 0.3801 | 0.3227 |
| Tb927.10.11370 | 56.6247 | 43.2355 | 10.8357 | 20.6784 | 27.7137 | 38.3723 | 0.3604 | 0.1559 |
| Tb927.10.11380 | 22.1575 | 14.4118 | 21.6713 | 29.4269 | 43.0731 | 27.1624 | -0.7806 | 0.4846 |
| Tb927.10.11410 | 637.6430 | 624.5127 | 501.1490 | 558.3155 | 531.5685 | 648.4494 | 0.0229 | 0.0292 |
| Tb927.10.11440 | 76.3202 | 93.6769 | 62.3050 | 96.6315 | 151.5905 | 110.3744 | -0.6236 | 0.8274 |
| Tb927.10.11460 | 4.9239 | 21.6177 | 8.1267 | 1.1930 | 5.3424 | 12.0722 | 0.9069 | 0.2399 |
| Tb927.10.1150 | 295.4331 | 218.5794 | 297.9805 | 301.8244 | 311.8624 | 322.5001 | -0.2075 | 0.3766 |
| Tb927.10.11520 | 44.3150 | 84.0690 | 46.0515 | 189.2865 | 253.0960 | 212.1257 | -1.9013 | 7.3292 |
| Tb927.10.11530 | 795.2073 | 936.7690 | 1034.8049 | 1054.1983 | 1160.3018 | 1193.8539 | -0.3021 | 1.3453 |
| Tb927.10.11560 | 56.6247 | 177.7459 | 162.5348 | 102.5964 | 107.1818 | 92.2661 | 0.3925 | 0.3434 |
| Tb927.10.11585 | 113.2493 | 168.1380 | 70.4318 | 115.7192 | 123.8768 | 95.2841 | 0.0761 | 0.0475 |
| Tb927.10.11590 | 9.8478 | 7.2059 | 21.6713 | 6.3626 | 4.6746 | 6.8984 | 1.1023 | 0.4281 |
| Tb927.10.11610 | 248.6562 | 295.4425 | 295.2716 | 365.0525 | 343.9168 | 407.0055 | -0.4110 | 1.2217 |
| Tb927.10.11630 | 88.6299 | 48.0394 | 73.1407 | 71.5789 | 51.4206 | 79.3316 | 0.0523 | 0.0259 |
| Tb927.10.11670 | 162.4882 | 232.9913 | 284.4359 | 183.3215 | 257.1028 | 257.3965 | -0.0402 | 0.0303 |
| Tb927.10.11680 | 83.7060 | 69.6572 | 48.7604 | 97.8245 | 64.1088 | 75.8824 | -0.2295 | 0.1668 |
| Tb927.10.11720 | 36.9291 | 33.6276 | 78.5585 | 12.7251 | 27.0459 | 25.8690 | 1.1762 | 1.0166 |
| Tb927.10.11750 | 1181.7322 | 1006.4262 | 1029.3871 | 1320.2333 | 1134.9254 | 1221.0164 | -0.1917 | 0.7276 |
| Tb927.10.11760 | 108.3255 | 206.5696 | 89.3941 | 77.9415 | 91.4885 | 111.6678 | 0.5291 | 0.5840 |
| Tb927.10.11800 | 32.0052 | 60.0493 | 78.5585 | 23.8596 | 55.4274 | 50.4445 | 0.3905 | 0.2248 |
| Tb927.10.11830 | 29.5433 | 28.8237 | 8.1267 | 14.3158 | 17.3628 | 48.7199 | -0.2629 | 0.0822 |
| Tb927.10.11840 | 428.3779 | 506.8161 | 457.8064 | 560.3038 | 660.1199 | 573.4293 | -0.3648 | 1.3689 |
| Tb927.10.11850 | 78.7821 | 110.4907 | 197.7507 | 145.5438 | 135.5633 | 172.0288 | -0.2331 | 0.2008 |
| Tb927.10.11870 | 115.7113 | 230.5893 | 254.6379 | 202.4093 | 230.0570 | 258.2588 | -0.2030 | 0.2085 |
| Tb927.10.11880 | 24.6194 | 31.2256 | 43.3426 | 103.7894 | 89.4851 | 111.2367 | -1.6253 | 3.4132 |
| Tb927.10.11890 | 88.6299 | 112.8927 | 86.6852 | 118.1052 | 93.8258 | 107.3563 | -0.1447 | 0.1227 |
| Tb927.10.1190 | 51.7008 | 36.0296 | 29.7980 | 12.3275 | 20.3679 | 20.2640 | 1.1521 | 1.0175 |
| Tb927.10.11900 | 49.2388 | 28.8237 | 21.6713 | 30.2222 | 72.1224 | 32.7674 | -0.4364 | 0.2231 |
| Tb927.10.11940 | 9.8478 | 19.2158 | 5.4178 | 14.3158 | 13.6899 | 16.3837 | -0.3511 | 0.1059 |
| Tb927.10.11950 | 81.2441 | 21.6177 | 46.0515 | 23.0643 | 46.4121 | 56.4806 | 0.2411 | 0.1035 |
| Tb927.10.11960 | 401.2966 | 261.8149 | 224.8398 | 206.3859 | 265.1164 | 232.3898 | 0.3366 | 0.5321 |
| Tb927.10.11970 | 677.0341 | 636.5225 | 441.5529 | 396.8653 | 395.3374 | 487.1993 | 0.4587 | 1.3847 |
| Tb927.10.11980 | 773.0498 | 689.3659 | 574.2897 | 640.2336 | 745.2643 | 598.4360 | 0.0389 | 0.0567 |
| Tb927.10.11990 | 88.6299 | 60.0493 | 140.8635 | 36.1871 | 33.0561 | 59.9298 | 1.1622 | 1.5727 |
| Tb927.10.12000 | 49.2388 | 57.6473 | 18.9624 | 54.4795 | 54.0918 | 57.3429 | -0.3887 | 0.2516 |

| | | | | | | | | |
|---|---|---|---|---|---|---|---|---|
| Tb927.10.12020 | 118.1732 | 103.2848 | 40.6337 | 127.2514 | 110.5208 | 110.8055 | -0.4042 | 0.3705 |
| Tb927.10.12030 | 24.6194 | 84.0690 | 37.9248 | 166.2221 | 92.8241 | 128.4827 | -1.3959 | 2.0581 |
| Tb927.10.12050 | 504.6981 | 660.5423 | 576.9986 | 526.1050 | 432.7341 | 513.4995 | 0.2439 | 0.6311 |
| Tb927.10.12070 | 39.3911 | 31.2256 | 48.7604 | 47.3216 | 38.7324 | 60.7921 | -0.3017 | 0.1859 |
| Tb927.10.12090 | 14.7717 | 4.8039 | 16.2535 | 31.4152 | 38.3985 | 34.4920 | -1.5542 | 1.2071 |
| Tb927.10.12140 | 157.5643 | 136.9124 | 121.9011 | 167.0175 | 165.9482 | 153.9205 | -0.2239 | 0.2959 |
| Tb927.10.12150 | 315.1286 | 427.5510 | 552.6183 | 361.4735 | 408.3595 | 369.0643 | 0.1828 | 0.2859 |
| Tb927.10.12170 | 465.3071 | 477.9924 | 528.2381 | 693.5201 | 721.5575 | 723.9006 | -0.5411 | 3.7475 |
| Tb927.10.12180 | 110.7874 | 127.3045 | 40.6337 | 72.3742 | 39.7341 | 80.1939 | 0.5425 | 0.4162 |
| Tb927.10.12190 | 71.3963 | 45.6375 | 46.0515 | 61.2397 | 97.4987 | 71.5709 | -0.4975 | 0.4473 |
| Tb927.10.12200 | 1802.1416 | 1796.6750 | 1785.1740 | 2012.5604 | 1585.6901 | 1660.7892 | 0.0341 | 0.0715 |
| Tb927.10.12230 | 49.2388 | 93.6769 | 86.6852 | 169.0058 | 155.9312 | 143.5729 | -1.0305 | 2.3164 |
| Tb927.10.12240 | 27.0814 | 21.6177 | 32.5070 | 30.6199 | 33.7239 | 34.0608 | -0.2819 | 0.1409 |
| Tb927.10.12250 | 388.9869 | 148.9223 | 203.1685 | 182.1286 | 276.4690 | 256.9653 | 0.0508 | 0.0306 |
| Tb927.10.12260 | 775.5118 | 624.5127 | 734.1156 | 896.3271 | 868.8073 | 861.8686 | -0.3006 | 1.3677 |
| Tb927.10.12270 | 46.7769 | 12.0099 | 37.9248 | 47.3216 | 32.0544 | 19.8329 | -0.0415 | 0.0133 |
| Tb927.10.12290 | 177.2598 | 129.7065 | 178.7883 | 203.6022 | 230.7248 | 234.5455 | -0.4641 | 0.9718 |
| Tb927.10.12310 | 44.3150 | 72.0592 | 78.5585 | 97.0292 | 89.1512 | 117.2728 | -0.6407 | 0.8084 |
| Tb927.10.12320 | 883.8372 | 1265.8392 | 1178.3774 | 854.9704 | 770.9746 | 804.0945 | 0.4536 | 2.2488 |
| Tb927.10.12370 | 841.9842 | 679.7580 | 642.0125 | 716.5845 | 715.5473 | 709.6727 | 0.0158 | 0.0230 |
| Tb927.10.12390 | 155.1024 | 184.9518 | 111.0655 | 145.9415 | 131.2226 | 178.4960 | -0.0093 | 0.0068 |
| Tb927.10.1240 | 224.0367 | 216.1775 | 238.3844 | 202.0116 | 201.3416 | 234.5455 | 0.0889 | 0.1090 |
| Tb927.10.12400 | 59.0866 | 64.8532 | 54.1783 | 12.7251 | 12.0204 | 4.7426 | 2.5882 | 4.7625 |
| Tb927.10.12410 | 12.3097 | 2.4020 | 21.6713 | 54.0818 | 37.0629 | 33.6297 | -1.7996 | 1.4309 |
| Tb927.10.12420 | 66.4724 | 12.0099 | 35.2159 | 105.3801 | 78.1326 | 61.2233 | -1.1076 | 1.0107 |
| Tb927.10.12430 | 147.7165 | 86.4710 | 116.4833 | 169.8011 | 120.8717 | 144.0041 | -0.3100 | 0.3484 |
| Tb927.10.12440 | 19.6955 | 4.8039 | 5.4178 | 11.9298 | 14.6916 | 11.2099 | -0.3342 | 0.0877 |
| Tb927.10.12450 | 324.9764 | 461.1786 | 186.9150 | 295.4618 | 246.7520 | 256.9653 | 0.2876 | 0.3504 |
| Tb927.10.12460 | 61.5486 | 124.9025 | 148.9902 | 116.1169 | 92.8241 | 73.2955 | 0.2457 | 0.1875 |
| Tb927.10.12470 | 14.7717 | 21.6177 | 21.6713 | 135.6023 | 136.2311 | 145.2975 | -2.8475 | 9.6100 |
| Tb927.10.1250 | 54.1627 | 28.8237 | 56.8872 | 83.9064 | 72.4563 | 55.1872 | -0.6027 | 0.5399 |
| Tb927.10.12500 | 66.4724 | 12.0099 | 54.1783 | 19.8830 | 39.0663 | 25.4378 | 0.6470 | 0.3448 |
| Tb927.10.12510 | 39.3911 | 28.8237 | 62.3050 | 32.6082 | 37.3968 | 31.9051 | 0.3485 | 0.2096 |
| Tb927.10.12520 | 379.1391 | 206.5696 | 390.0835 | 176.1637 | 182.6432 | 165.9927 | 0.8922 | 2.7324 |
| Tb927.10.12540 | 800.1312 | 715.7876 | 725.9888 | 760.3271 | 750.6067 | 819.6159 | -0.0554 | 0.1183 |
| Tb927.10.12660 | 265.8897 | 225.7854 | 279.0181 | 1043.4615 | 1145.9441 | 1238.2624 | -2.1555 | 45.7938 |
| Tb927.10.12700 | 667.1863 | 710.9837 | 845.1810 | 629.0991 | 645.4283 | 646.2936 | 0.2091 | 0.6785 |
| Tb927.10.12710 | 135.4068 | 72.0592 | 70.4318 | 31.0175 | 46.0782 | 46.9953 | 1.1647 | 1.7602 |
| Tb927.10.12720 | 27.0814 | 21.6177 | 13.5446 | 47.3216 | 30.0510 | 31.0428 | -0.7933 | 0.5103 |
| Tb927.10.12730 | 228.9606 | 189.7558 | 62.3050 | 108.5614 | 86.4800 | 57.7741 | 0.9311 | 1.0911 |
| Tb927.10.12750 | 1395.9212 | 1349.9082 | 1446.5598 | 1521.0519 | 1358.6383 | 1435.7290 | -0.0420 | 0.1107 |
| Tb927.10.12760 | 2.4619 | 4.8039 | 5.4178 | 2.7836 | 31.0527 | 18.1083 | -2.0413 | 0.7380 |
| Tb927.10.12780 | 17.2336 | 9.6079 | 8.1267 | 378.1753 | 320.2099 | 370.3577 | -4.9234 | 26.5058 |
| Tb927.10.12830 | 214.1890 | 175.3439 | 181.4972 | 199.2280 | 247.0859 | 186.2567 | -0.1484 | 0.1819 |
| Tb927.10.12840 | 36.9291 | 48.0394 | 2.7089 | 28.6316 | 38.3985 | 30.1805 | -0.1384 | 0.0406 |
| Tb927.10.12850 | 4.9239 | 9.6079 | 8.1267 | 25.8479 | 24.3747 | 17.6771 | -1.5843 | 0.9066 |
| Tb927.10.12860 | 123.0971 | 122.5006 | 73.1407 | 215.5321 | 134.8955 | 160.3877 | -0.6750 | 1.0733 |
| Tb927.10.12870 | 2.4619 | 45.6375 | 27.0891 | 31.8129 | 56.7630 | 56.0495 | -0.9424 | 0.5103 |
| Tb927.10.12880 | 54.1627 | 40.8335 | 70.4318 | 129.2397 | 108.1835 | 111.2367 | -1.0824 | 2.0949 |
| Tb927.10.12900 | 19.6955 | 7.2059 | 2.7089 | 23.0643 | 17.3628 | 20.6952 | -1.0324 | 0.4442 |
| Tb927.10.12910 | 86.1680 | 208.9716 | 178.7883 | 102.9941 | 180.3059 | 121.5843 | 0.2257 | 0.1762 |
| Tb927.10.12920 | 39.3911 | 16.8138 | 75.8496 | 55.6725 | 41.4036 | 38.8035 | -0.0514 | 0.0180 |
| Tb927.10.12930 | 96.0157 | 7.2059 | 62.3050 | 33.8012 | 78.8004 | 59.4987 | -0.0592 | 0.0168 |
| Tb927.10.12940 | 201.8793 | 115.2947 | 121.9011 | 91.0643 | 89.4851 | 75.0201 | 0.7813 | 1.4230 |
| Tb927.10.12970 | 381.6010 | 377.1096 | 514.6936 | 468.4442 | 474.1377 | 448.8270 | -0.1312 | 0.2400 |
| Tb927.10.12980 | 155.1024 | 177.7459 | 75.8496 | 126.8537 | 139.5701 | 158.2320 | -0.0493 | 0.0299 |
| Tb927.10.1300 | 88.6299 | 21.6177 | 140.8635 | 113.7309 | 84.1427 | 85.3677 | -0.1802 | 0.0852 |
| Tb927.10.13000 | 923.2283 | 1342.7023 | 1384.2548 | 1019.6019 | 998.0265 | 969.6560 | 0.2884 | 0.9433 |
| Tb927.10.13030 | 98.4777 | 79.2651 | 197.7507 | 54.4795 | 84.1427 | 80.1939 | 0.7730 | 0.9307 |
| Tb927.10.1310 | 142.7926 | 64.8532 | 100.2298 | 104.1871 | 116.5310 | 115.1170 | -0.1264 | 0.0919 |
| Tb927.10.13100 | 140.3307 | 146.5203 | 37.9248 | 122.0818 | 118.5344 | 106.4940 | -0.0898 | 0.0468 |
| Tb927.10.13110 | 4.9239 | 31.2256 | 2.7089 | 23.8596 | 16.0272 | 17.2460 | -0.5401 | 0.1621 |
| Tb927.10.13120 | 7.3858 | 74.4611 | 56.8872 | 72.7719 | 54.0918 | 66.8282 | -0.4818 | 0.2486 |
| Tb927.10.13130 | 135.4068 | 110.4907 | 37.9248 | 49.7076 | 38.7324 | 45.2707 | 1.0919 | 1.3132 |
| Tb927.10.13140 | 46.7769 | 45.6375 | 40.6337 | 29.4269 | 13.0221 | 8.6230 | 1.3821 | 1.1786 |
| Tb927.10.13150 | 620.4094 | 732.6014 | 625.7590 | 433.0524 | 501.8514 | 612.2328 | 0.3561 | 1.0738 |
| Tb927.10.13170 | 2.4619 | 2.4020 | 5.4178 | 26.6433 | 12.0204 | 11.2099 | -2.2961 | 0.9852 |
| Tb927.10.13200 | 88.6299 | 62.4513 | 83.9763 | 53.2865 | 44.4087 | 54.7560 | 0.6242 | 0.7527 |
| Tb927.10.13240 | 96.0157 | 40.8335 | 18.9624 | 158.6666 | 169.9550 | 168.5796 | -1.6655 | 3.1325 |
| Tb927.10.1330 | 29.5433 | 9.6079 | 13.5446 | 31.0175 | 25.3764 | 37.5100 | -0.8301 | 0.4689 |

| | | | | | | | | |
|---|---|---|---|---|---|---|---|---|
| Tb927.10.13320 | 150.1785 | 278.6287 | 230.2576 | 243.3683 | 176.2991 | 203.5027 | 0.0815 | 0.0707 |
| Tb927.10.13330 | 1376.2256 | 1522.8502 | 1519.7005 | 1205.7070 | 1179.3341 | 1184.7998 | 0.3075 | 2.4435 |
| Tb927.10.13335 | 29.5433 | 31.2256 | 16.2535 | 33.4035 | 54.7596 | 38.8035 | -0.7150 | 0.4908 |
| Tb927.10.13360 | 12.3097 | 31.2256 | 10.8357 | 79.1345 | 64.1088 | 27.1624 | -1.6386 | 1.4186 |
| Tb927.10.13380 | 12.3097 | 21.6177 | 13.5446 | 25.8479 | 13.3560 | 9.4853 | -0.0331 | 0.0085 |
| Tb927.10.13390 | 64.0105 | 64.8532 | 73.1407 | 5.9649 | 3.6729 | 10.3476 | 3.3528 | 8.1922 |
| Tb927.10.1340 | 997.0866 | 1193.7800 | 1099.8189 | 992.5609 | 975.9891 | 1159.7931 | 0.0736 | 0.1678 |
| Tb927.10.13400 | 96.0157 | 103.2848 | 178.7883 | 83.9064 | 36.7290 | 117.2728 | 0.6677 | 0.5953 |
| Tb927.10.13410 | 4.9239 | 24.0197 | 5.4178 | 0.3977 | 2.0034 | 2.5869 | 2.7931 | 1.1437 |
| Tb927.10.13420 | 192.0315 | 177.7459 | 246.5111 | 338.4092 | 343.2490 | 360.0101 | -0.7613 | 3.2059 |
| Tb927.10.13430 | 283.1233 | 290.6386 | 203.1685 | 400.8419 | 428.0595 | 441.9286 | -0.7059 | 3.0729 |
| Tb927.10.13440 | 627.7952 | 658.1403 | 791.0027 | 605.2395 | 677.1488 | 608.3524 | 0.1333 | 0.3198 |
| Tb927.10.13450 | 182.1837 | 81.6670 | 73.1407 | 540.0231 | 553.2720 | 550.5784 | -2.2817 | 15.0392 |
| Tb927.10.13470 | 147.7165 | 252.2070 | 176.0794 | 289.4969 | 303.8488 | 241.0128 | -0.5330 | 1.1246 |
| Tb927.10.13480 | 108.3255 | 134.5104 | 86.6852 | 83.9064 | 78.1326 | 82.7808 | 0.4329 | 0.5538 |
| Tb927.10.13490 | 182.1837 | 235.3932 | 165.2437 | 77.5438 | 76.7970 | 89.6792 | 1.2595 | 5.0040 |
| Tb927.10.1350 | 802.5931 | 710.9837 | 560.7451 | 557.1225 | 586.3280 | 577.7408 | 0.2712 | 0.8250 |
| Tb927.10.13513 | 253.5800 | 192.1578 | 116.4833 | 264.0467 | 290.4928 | 276.7982 | -0.5599 | 1.0777 |
| Tb927.10.13530 | 36.9291 | 48.0394 | 35.2159 | 9.9415 | 3.6729 | 6.0361 | 2.6212 | 3.5409 |
| Tb927.10.13550 | 142.7926 | 86.4710 | 65.0139 | 83.1111 | 74.1258 | 56.9118 | 0.4613 | 0.4427 |
| Tb927.10.13560 | 61.5486 | 40.8335 | 16.2535 | 51.2982 | 65.1105 | 47.8576 | -0.4619 | 0.2891 |
| Tb927.10.13570 | 36.9291 | 26.4217 | 21.6713 | 60.4444 | 40.7358 | 34.9231 | -0.6750 | 0.4751 |
| Tb927.10.13640 | 64.0105 | 67.2552 | 56.8872 | 63.2280 | 62.4393 | 38.8035 | 0.1940 | 0.1226 |
| Tb927.10.13650 | 86.1680 | 112.8927 | 94.8120 | 233.8244 | 217.3688 | 146.5909 | -1.0240 | 2.5575 |
| Tb927.10.13660 | 86.1680 | 48.0394 | 78.5585 | 32.6082 | 17.3628 | 30.6116 | 1.4023 | 1.9822 |
| Tb927.10.13670 | 327.4383 | 242.5992 | 181.4972 | 312.5613 | 351.2626 | 307.4098 | -0.3671 | 0.6865 |
| Tb927.10.13680 | 68.9344 | 93.6769 | 119.1922 | 31.4152 | 56.0952 | 26.7313 | 1.2959 | 1.9551 |
| Tb927.10.13690 | 66.4724 | 76.8631 | 48.7604 | 7.1579 | 5.0085 | 5.1738 | 3.4750 | 9.5672 |
| Tb927.10.13710 | 452.9973 | 338.6780 | 422.5905 | 332.0466 | 342.5812 | 281.5409 | 0.3431 | 0.8837 |
| Tb927.10.13740 | 485.0026 | 672.5521 | 679.9373 | 602.8535 | 690.1709 | 597.5737 | -0.0423 | 0.0599 |
| Tb927.10.13750 | 66.4724 | 110.4907 | 86.6852 | 92.2573 | 88.1495 | 76.3135 | 0.0391 | 0.0230 |
| Tb927.10.13760 | 9.8478 | 48.0394 | 2.7089 | 17.8947 | 11.3526 | 14.6591 | 0.4771 | 0.1375 |
| Tb927.10.13770 | 243.7323 | 295.4425 | 279.0181 | 366.2454 | 324.8845 | 377.2561 | -0.3844 | 1.0738 |
| Tb927.10.13780 | 9.8478 | 7.2059 | 8.1267 | 268.4209 | 242.4113 | 225.0602 | -4.8695 | 18.5474 |
| Tb927.10.13790 | 7.3858 | 26.4217 | 13.5446 | 0.3977 | 3.6729 | 0.8623 | 3.2368 | 1.7187 |
| Tb927.10.13810 | 1181.7322 | 989.6124 | 872.2701 | 1176.6778 | 1239.4361 | 1010.6153 | -0.1703 | 0.4540 |
| Tb927.10.13820 | 519.4698 | 497.2082 | 419.8816 | 415.5554 | 434.0697 | 350.5248 | 0.2603 | 0.6564 |
| Tb927.10.13850 | 76.3202 | 60.0493 | 27.0891 | 62.4327 | 61.1037 | 38.3723 | 0.0191 | 0.0081 |
| Tb927.10.13870 | 152.6404 | 124.9025 | 132.7368 | 62.8304 | 111.8564 | 98.3022 | 0.5868 | 0.8333 |
| Tb927.10.1390 | 51.7008 | 69.6572 | 46.0515 | 44.9357 | 45.0765 | 43.9773 | 0.3249 | 0.2434 |
| Tb927.10.13900 | 450.5354 | 326.6682 | 344.0320 | 302.6197 | 256.1011 | 255.6719 | 0.4620 | 1.3181 |
| Tb927.10.13960 | 88.6299 | 81.6670 | 111.0655 | 87.8830 | 80.1360 | 107.7875 | 0.0267 | 0.0159 |
| Tb927.10.13970 | 369.2913 | 264.2169 | 265.4735 | 370.2220 | 424.7205 | 425.5449 | -0.4400 | 1.2401 |
| Tb927.10.140 | 34.4672 | 19.2158 | 51.4694 | 67.6023 | 60.4359 | 56.9118 | -0.8254 | 0.7749 |
| Tb927.10.1400 | 7.3858 | 31.2256 | 8.1267 | 8.3509 | 10.3509 | 8.6230 | 0.7825 | 0.2827 |
| Tb927.10.14000 | 322.5144 | 237.7952 | 289.8537 | 248.5379 | 220.7078 | 343.1953 | 0.0659 | 0.0636 |
| Tb927.10.14010 | 68.9344 | 115.2947 | 43.3426 | 96.6315 | 94.8275 | 97.4399 | -0.3366 | 0.2799 |
| Tb927.10.14040 | 91.0919 | 122.5006 | 111.0655 | 85.0994 | 83.8088 | 95.2841 | 0.2981 | 0.3383 |
| Tb927.10.14080 | 34.4672 | 19.2158 | 18.9624 | 56.4678 | 46.0782 | 32.3362 | -0.8904 | 0.6768 |
| Tb927.10.14090 | 39.3911 | 79.2651 | 97.5209 | 63.6257 | 57.0969 | 78.4693 | 0.1150 | 0.0636 |
| Tb927.10.1410 | 160.0262 | 129.7065 | 70.4318 | 150.7134 | 75.7953 | 120.2908 | 0.0596 | 0.0306 |
| Tb927.10.14140 | 388.9869 | 336.2761 | 251.9290 | 320.9121 | 375.6373 | 412.6104 | -0.1799 | 0.2802 |
| Tb927.10.14150 | 49.2388 | 81.6670 | 48.7604 | 129.2397 | 126.5480 | 137.5368 | -1.1245 | 2.4468 |
| Tb927.10.14160 | 418.5302 | 264.2169 | 390.0835 | 429.0758 | 403.0171 | 441.0663 | -0.2486 | 0.4862 |
| Tb927.10.14170 | 320.0525 | 220.9814 | 344.0320 | 331.6490 | 375.6373 | 436.3237 | -0.3721 | 0.7818 |
| Tb927.10.14180 | 108.3255 | 60.0493 | 86.6852 | 127.6491 | 130.2209 | 79.3316 | -0.4052 | 0.3913 |
| Tb927.10.1420 | 541.6273 | 504.4141 | 633.8858 | 508.2103 | 549.5991 | 572.9982 | 0.0408 | 0.0640 |
| Tb927.10.14200 | 265.8897 | 288.2366 | 154.4081 | 182.1286 | 192.9941 | 291.0262 | 0.0931 | 0.0756 |
| Tb927.10.14240 | 1120.1837 | 855.1020 | 872.2701 | 1024.3738 | 1106.5439 | 1082.1861 | -0.1738 | 0.5230 |
| Tb927.10.14260 | 108.3255 | 40.8335 | 40.6337 | 62.0351 | 63.7749 | 100.8891 | -0.2524 | 0.1412 |
| Tb927.10.1430 | 68.9344 | 108.0887 | 59.5961 | 109.3567 | 166.2821 | 147.0221 | -0.8322 | 1.3449 |
| Tb927.10.14300 | 691.8057 | 562.0614 | 617.6323 | 362.2688 | 324.5506 | 341.9018 | 0.8635 | 7.5131 |
| Tb927.10.14330 | 216.6509 | 177.7459 | 176.0794 | 127.6491 | 123.5429 | 191.4305 | 0.3682 | 0.5175 |
| Tb927.10.14350 | 231.4226 | 194.5597 | 83.9763 | 106.5730 | 110.8547 | 54.3249 | 0.9099 | 1.1778 |
| Tb927.10.14360 | 36.9291 | 31.2256 | 27.0891 | 60.4444 | 67.4478 | 50.4445 | -0.9030 | 0.9595 |
| Tb927.10.14370 | 283.1233 | 379.5116 | 289.8537 | 320.1168 | 342.5812 | 275.5048 | 0.0228 | 0.0229 |
| Tb927.10.14400 | 88.6299 | 184.9518 | 173.3705 | 22.6667 | 38.3985 | 49.5822 | 2.0145 | 5.1874 |
| Tb927.10.14440 | 285.5853 | 290.6386 | 384.6657 | 407.9998 | 350.9287 | 341.9018 | -0.1991 | 0.3623 |
| Tb927.10.14450 | 344.6719 | 434.7569 | 479.4777 | 317.7308 | 376.6390 | 371.2200 | 0.2388 | 0.5067 |
| Tb927.10.14480 | 81.2441 | 76.8631 | 81.2674 | 79.5321 | 80.1360 | 68.5528 | 0.0676 | 0.0443 |

| | | | | | | | | |
|---|---|---|---|---|---|---|---|---|
| Tb927.10.14510 | 9.8478 | 16.8138 | 21.6713 | 0.7953 | 1.0017 | 2.1557 | 3.6249 | 2.5976 |
| Tb927.10.14530 | 12.3097 | 2.4020 | 10.8357 | 86.2924 | 53.4240 | 65.9659 | -3.0227 | 4.3990 |
| Tb927.10.14615 | 189.5695 | 206.5696 | 254.6379 | 258.4794 | 254.0977 | 263.4326 | -0.2568 | 0.4726 |
| Tb927.10.14620 | 24.6194 | 50.4414 | 21.6713 | 19.4854 | 16.3611 | 24.1444 | 0.6976 | 0.4178 |
| Tb927.10.14630 | 9.8478 | 36.0296 | 18.9624 | 5.5672 | 5.3424 | 13.7968 | 1.4010 | 0.7208 |
| Tb927.10.14670 | 4.9239 | 2.4020 | 2.7089 | 0.3977 | 3.0051 | 8.1918 | -0.2022 | 0.0240 |
| Tb927.10.1470 | 14.7717 | 21.6177 | 8.1267 | 8.7485 | 11.0187 | 10.7787 | 0.5517 | 0.1986 |
| Tb927.10.14720 | 32.0052 | 69.6572 | 40.6337 | 12.3275 | 0.3339 | 6.8984 | 2.8730 | 2.3011 |
| Tb927.10.14730 | 177.2598 | 240.1972 | 235.6755 | 249.3332 | 243.4130 | 273.7802 | -0.2314 | 0.3874 |
| Tb927.10.14740 | 39.3911 | 24.0197 | 37.9248 | 20.6784 | 13.0221 | 21.9886 | 0.8643 | 0.6045 |
| Tb927.10.14780 | 46.7769 | 16.8138 | 27.0891 | 11.5322 | 10.6848 | 3.0180 | 1.8396 | 1.3027 |
| Tb927.10.14810 | 105.8635 | 81.6670 | 105.6476 | 104.5847 | 93.4919 | 75.8824 | 0.0953 | 0.0693 |
| Tb927.10.14820 | 14.7717 | 9.6079 | 10.8357 | 9.1462 | 9.3492 | 16.8148 | -0.0005 | 0.0001 |
| Tb927.10.14830 | 14.7717 | 12.0099 | 24.3802 | 10.3392 | 7.6797 | 7.3295 | 1.0060 | 0.4745 |
| Tb927.10.14840 | 9.8478 | 14.4118 | 24.3802 | 9.1462 | 8.0136 | 8.6230 | 0.9085 | 0.4003 |
| Tb927.10.14880 | 17.2336 | 9.6079 | 21.6713 | 1.9883 | 1.6695 | 2.5869 | 2.9599 | 2.0821 |
| Tb927.10.14890 | 216.6509 | 134.5104 | 181.4972 | 276.3741 | 291.8284 | 306.9787 | -0.7176 | 2.2324 |
| Tb927.10.1490 | 1442.6981 | 1455.5950 | 1470.9400 | 1202.5257 | 1316.9008 | 1185.2309 | 0.2375 | 1.4302 |
| Tb927.10.14910 | 1895.6954 | 1604.5172 | 1582.0055 | 1395.3911 | 1258.8022 | 1266.7183 | 0.3748 | 2.7390 |
| Tb927.10.14920 | 8173.6478 | 7840.0362 | 8535.7864 | 6382.0554 | 6559.1276 | 6789.3167 | 0.3150 | 5.6375 |
| Tb927.10.14930 | 179.7218 | 112.8927 | 154.4081 | 247.7426 | 191.6585 | 253.9473 | -0.6339 | 1.3739 |
| Tb927.10.14950 | 1893.2335 | 2003.2446 | 2210.4734 | 1681.7068 | 1792.3741 | 1797.8949 | 0.2112 | 1.2625 |
| Tb927.10.14980 | 711.5013 | 876.7197 | 793.7116 | 591.3214 | 636.0791 | 641.5510 | 0.3502 | 1.6738 |
| Tb927.10.14990 | 22.1575 | 14.4118 | 40.6337 | 53.2865 | 46.0782 | 60.7921 | -1.0654 | 0.9781 |
| Tb927.10.15000 | 12.3097 | 4.8039 | 65.0139 | 29.4269 | 35.7273 | 19.4017 | -0.0574 | 0.0143 |
| Tb927.10.15010 | 137.8688 | 69.6572 | 18.9624 | 29.0292 | 34.0578 | 58.2052 | 0.9066 | 0.6098 |
| Tb927.10.15020 | 248.6562 | 206.5696 | 308.8161 | 171.3917 | 168.2855 | 137.1057 | 0.6766 | 1.8632 |
| Tb927.10.15040 | 214.1890 | 288.2366 | 178.7883 | 215.1344 | 202.6772 | 212.9880 | 0.1148 | 0.1308 |
| Tb927.10.15090 | 61.5486 | 105.6868 | 113.7744 | 79.9298 | 77.7987 | 91.8349 | 0.1693 | 0.1283 |
| Tb927.10.1510 | 4.9239 | 2.4020 | 2.7089 | 0.3977 | 4.3407 | 4.3115 | 0.1495 | 0.0174 |
| Tb927.10.15100 | 73.8583 | 86.4710 | 70.4318 | 74.7602 | 84.8105 | 82.7808 | -0.0689 | 0.0450 |
| Tb927.10.15110 | 81.2441 | 72.0592 | 89.3941 | 78.7368 | 80.4699 | 91.8349 | -0.0505 | 0.0308 |
| Tb927.10.15120 | 49.2388 | 93.6769 | 32.5070 | 7.1579 | 11.6865 | 13.3656 | 2.4509 | 3.8451 |
| Tb927.10.15130 | 68.9344 | 36.0296 | 70.4318 | 69.9883 | 48.7494 | 75.0201 | -0.1464 | 0.0821 |
| Tb927.10.15160 | 179.7218 | 216.1775 | 227.5487 | 248.9356 | 195.9992 | 206.5208 | -0.0643 | 0.0658 |
| Tb927.10.15170 | 115.7113 | 141.7163 | 211.2953 | 155.4853 | 155.2634 | 179.7895 | -0.0700 | 0.0570 |
| Tb927.10.1520 | 196.9554 | 151.3242 | 132.7368 | 198.0350 | 141.2396 | 155.2139 | -0.0373 | 0.0274 |
| Tb927.10.15200 | 4.9239 | 40.8335 | 32.5070 | 18.6900 | 27.7137 | 33.6297 | -0.0331 | 0.0094 |
| Tb927.10.15230 | 132.9449 | 225.7854 | 192.3329 | 67.2046 | 79.8021 | 90.5415 | 1.2146 | 3.7076 |
| Tb927.10.15250 | 46.7769 | 79.2651 | 40.6337 | 56.0701 | 33.3900 | 49.1511 | 0.2726 | 0.1627 |
| Tb927.10.15280 | 1115.2598 | 1023.2400 | 866.8523 | 639.0406 | 730.2389 | 703.6366 | 0.5370 | 3.6809 |
| Tb927.10.15310 | 27.0814 | 24.0197 | 35.2159 | 147.5321 | 91.4885 | 136.2434 | -2.1258 | 5.3858 |
| Tb927.10.15320 | 167.4121 | 115.2947 | 170.6615 | 151.1110 | 116.1971 | 180.2206 | 0.0178 | 0.0127 |
| Tb927.10.15330 | 2.4619 | 2.4020 | 21.6713 | 8.3509 | 12.3543 | 11.6410 | -0.3106 | 0.0658 |
| Tb927.10.15370 | 27.0814 | 9.6079 | 13.5446 | 48.9123 | 17.0289 | 6.0361 | -0.5182 | 0.1587 |
| Tb927.10.15390 | 100.9396 | 117.6966 | 116.4833 | 78.3391 | 90.1529 | 85.3677 | 0.3997 | 0.5334 |
| Tb927.10.1540 | 408.6824 | 353.0899 | 268.1824 | 291.4852 | 268.4554 | 305.2541 | 0.2546 | 0.4849 |
| Tb927.10.15420 | 110.7874 | 91.2749 | 176.0794 | 52.0935 | 43.0731 | 43.9773 | 1.4379 | 3.5740 |
| Tb927.10.15440 | 4.9239 | 36.0296 | 21.6713 | 586.9471 | 456.4410 | 493.6666 | -4.6116 | 35.0339 |
| Tb927.10.15460 | 420.9921 | 444.3648 | 371.1211 | 283.1344 | 261.7774 | 260.4145 | 0.6203 | 3.0668 |
| Tb927.10.15470 | 411.1443 | 307.4524 | 430.7172 | 438.6197 | 428.0595 | 420.8023 | -0.1662 | 0.3236 |
| Tb927.10.15490 | 485.0026 | 586.0811 | 598.6699 | 431.0641 | 389.9950 | 389.3283 | 0.4635 | 2.1041 |
| Tb927.10.1550 | 270.8136 | 184.9518 | 219.4220 | 168.6081 | 207.0179 | 172.4599 | 0.2998 | 0.4828 |
| Tb927.10.15510 | 78.7821 | 88.8730 | 97.5209 | 59.2514 | 75.4614 | 73.2955 | 0.3483 | 0.3609 |
| Tb927.10.15520 | 494.8504 | 341.0800 | 238.3844 | 341.5905 | 306.5200 | 376.3938 | 0.0713 | 0.0670 |
| Tb927.10.15530 | 78.7821 | 62.4513 | 116.4833 | 51.6959 | 50.4189 | 43.9773 | 0.8128 | 1.1009 |
| Tb927.10.15550 | 1629.8057 | 1736.6257 | 1974.7979 | 1443.5081 | 1406.7198 | 1369.7631 | 0.3388 | 2.6094 |
| Tb927.10.15580 | 9.8478 | 4.8039 | 8.1267 | 7.1579 | 6.3441 | 15.0902 | -0.3272 | 0.0751 |
| Tb927.10.15590 | 7.3858 | 26.4217 | 21.6713 | 25.4503 | 16.0272 | 17.6771 | -0.0928 | 0.0254 |
| Tb927.10.15600 | 41.8530 | 36.0296 | 18.9624 | 66.0117 | 90.8207 | 40.0969 | -1.0186 | 0.9300 |
| Tb927.10.15610 | 194.4934 | 110.4907 | 78.5585 | 107.3684 | 124.2107 | 134.9499 | 0.0692 | 0.0423 |
| Tb927.10.15640 | 76.3202 | 204.1676 | 227.5487 | 217.9180 | 155.9312 | 175.0468 | -0.1136 | 0.0752 |
| Tb927.10.15650 | 41.8530 | 31.2256 | 10.8357 | 38.1754 | 47.7477 | 28.8870 | -0.4442 | 0.2242 |
| Tb927.10.15670 | 238.8084 | 259.4130 | 289.8537 | 165.4268 | 141.2396 | 129.3450 | 0.8524 | 3.3071 |
| Tb927.10.15690 | 915.8425 | 886.3276 | 839.7632 | 899.1107 | 905.5363 | 978.7102 | -0.0743 | 0.1963 |
| Tb927.10.1570 | 4.9239 | 9.6079 | 24.3802 | 17.0994 | 16.0272 | 9.4853 | -0.1473 | 0.0348 |
| Tb927.10.15720 | 268.3517 | 175.3439 | 281.7270 | 163.8362 | 207.0179 | 203.0716 | 0.3352 | 0.5321 |
| Tb927.10.15740 | 98.4777 | 43.2355 | 108.3565 | 88.2807 | 76.4631 | 97.0087 | -0.0704 | 0.0380 |
| Tb927.10.15760 | 66.4724 | 36.0296 | 24.3802 | 69.1929 | 56.0952 | 48.2888 | -0.4465 | 0.3018 |
| Tb927.10.15780 | 12.3097 | 45.6375 | 27.0891 | 44.5380 | 31.3866 | 30.1805 | -0.3163 | 0.1402 |

| | | | | | | | | |
|---|---|---|---|---|---|---|---|---|
| Tb927.10.1580 | 71.3963 | 67.2552 | 62.3050 | 55.2748 | 48.7494 | 43.9773 | 0.4421 | 0.4276 |
| Tb927.10.15800 | 189.5695 | 127.3045 | 105.6476 | 66.4093 | 91.8224 | 90.9726 | 0.7638 | 1.2850 |
| Tb927.10.15820 | 145.2546 | 86.4710 | 148.9902 | 55.2748 | 53.0901 | 54.7560 | 1.2200 | 2.9919 |
| Tb927.10.15840 | 258.5039 | 230.5893 | 327.7785 | 147.9298 | 164.9465 | 144.8664 | 0.8319 | 3.1278 |
| Tb927.10.15860 | 29.5433 | 40.8335 | 35.2159 | 57.6608 | 56.0952 | 60.3610 | -0.7204 | 0.7108 |
| Tb927.10.15870 | 14.7717 | 21.6177 | 10.8357 | 56.4678 | 50.4189 | 50.4445 | -1.7259 | 2.0692 |
| Tb927.10.15880 | 145.2546 | 136.9124 | 100.2298 | 123.6725 | 97.1648 | 120.2908 | 0.1691 | 0.1621 |
| Tb927.10.15890 | 24.6194 | 4.8039 | 18.9624 | 28.2339 | 25.0425 | 23.2821 | -0.6684 | 0.3079 |
| Tb927.10.15930 | 9.8478 | 36.0296 | 24.3802 | 21.8713 | 12.6882 | 12.9345 | 0.5668 | 0.2411 |
| Tb927.10.15940 | 2.4619 | 14.4118 | 8.1267 | 68.7953 | 78.8004 | 96.1464 | -3.2780 | 5.6260 |
| Tb927.10.15960 | 7.3858 | 9.6079 | 18.9624 | 108.1637 | 106.8479 | 78.0381 | -3.0472 | 6.5020 |
| Tb927.10.15970 | 32.0052 | 67.2552 | 48.7604 | 68.7953 | 88.4834 | 96.1464 | -0.7739 | 0.8850 |
| Tb927.10.16010 | 7.3858 | 9.6079 | 2.7089 | 4.3743 | 0.3339 | 0.8623 | 1.8366 | 0.4471 |
| Tb927.10.16040 | 492.3884 | 492.4042 | 704.3175 | 424.7016 | 417.7086 | 514.3618 | 0.3141 | 0.7602 |
| Tb927.10.16050 | 44.3150 | 79.2651 | 70.4318 | 54.4795 | 12.3543 | 21.9886 | 1.1290 | 0.8813 |
| Tb927.10.16070 | 241.2703 | 240.1972 | 387.3746 | 380.1636 | 393.0001 | 355.2675 | -0.3819 | 0.8116 |
| Tb927.10.16080 | 44.3150 | 96.0789 | 111.0655 | 33.0058 | 80.1360 | 79.3316 | 0.3828 | 0.2428 |
| Tb927.10.16100 | 224.0367 | 281.0307 | 330.4874 | 242.1753 | 275.4673 | 232.8209 | 0.1519 | 0.2154 |
| Tb927.10.16120 | 248.6562 | 278.6287 | 268.1824 | 270.4092 | 290.4928 | 377.6873 | -0.2380 | 0.4071 |
| Tb927.10.16125 | 81.2441 | 158.5301 | 119.1922 | 138.3859 | 127.5497 | 144.0041 | -0.1900 | 0.1785 |
| Tb927.10.16140 | 39.3911 | 31.2256 | 75.8496 | 75.9532 | 102.1733 | 87.9546 | -0.8726 | 1.0204 |
| Tb927.10.1615 | 312.6666 | 300.2465 | 260.0557 | 378.1753 | 379.6441 | 385.0168 | -0.3866 | 1.2357 |
| Tb927.10.16160 | 61.5486 | 182.5499 | 157.1170 | 134.8070 | 135.8972 | 151.7647 | -0.0750 | 0.0450 |
| Tb927.10.16180 | 364.3674 | 329.0701 | 387.3746 | 308.9823 | 391.6645 | 343.6264 | 0.0477 | 0.0610 |
| Tb927.10.16190 | 49.2388 | 72.0592 | 86.6852 | 39.7661 | 27.3798 | 38.8035 | 0.9723 | 1.2182 |
| Tb927.10.1630 | 54.1627 | 79.2651 | 5.4178 | 131.6257 | 79.1343 | 109.0809 | -1.1929 | 1.0199 |
| Tb927.10.16400 | 44.3150 | 21.6177 | 48.7604 | 3.5789 | 2.6712 | 5.6049 | 3.2828 | 4.7719 |
| Tb927.10.16420 | 265.8897 | 324.2662 | 241.0933 | 17.4971 | 22.0374 | 23.7132 | 3.7182 | 41.5116 |
| Tb927.10.1660 | 233.8845 | 367.5017 | 411.7548 | 263.2513 | 322.2133 | 275.0736 | 0.2332 | 0.3491 |
| Tb927.10.1680 | 125.5590 | 84.0690 | 192.3329 | 108.1637 | 87.1478 | 126.3269 | 0.3174 | 0.2976 |
| Tb927.10.1690 | 44.3150 | 26.4217 | 81.2674 | 39.3684 | 30.3849 | 51.7380 | 0.3168 | 0.1696 |
| Tb927.10.1710 | 568.7086 | 809.4645 | 660.9749 | 794.5259 | 834.4156 | 854.1079 | -0.2833 | 0.9428 |
| Tb927.10.1720 | 209.2651 | 146.5203 | 121.9011 | 161.4502 | 155.2634 | 194.0174 | -0.0930 | 0.0819 |
| Tb927.10.1740 | 457.9212 | 511.6200 | 517.4025 | 453.3331 | 441.4155 | 415.6285 | 0.1816 | 0.4728 |
| Tb927.10.1750 | 86.1680 | 122.5006 | 108.3565 | 106.5730 | 91.1546 | 96.1464 | 0.1100 | 0.0898 |
| Tb927.10.180 | 211.7270 | 132.1085 | 165.2437 | 155.8830 | 141.2396 | 152.6270 | 0.1787 | 0.2047 |
| Tb927.10.1800 | 251.1181 | 245.0011 | 360.2855 | 292.2806 | 293.4979 | 293.6130 | -0.0422 | 0.0447 |
| Tb927.10.1830 | 342.2100 | 350.6879 | 335.9053 | 271.6022 | 244.7486 | 263.4326 | 0.4007 | 1.2936 |
| Tb927.10.1850 | 93.5538 | 91.2749 | 13.5446 | 56.4678 | 59.7681 | 58.6364 | 0.1890 | 0.0820 |
| Tb927.10.1870 | 2.4619 | 9.6079 | 43.3426 | 3.5789 | 8.0136 | 5.6049 | 1.6725 | 0.6805 |
| Tb927.10.1880 | 22.1575 | 36.0296 | 54.1783 | 66.4093 | 90.1529 | 62.9479 | -0.9755 | 1.0738 |
| Tb927.10.1900 | 681.9580 | 783.0428 | 674.5195 | 665.6839 | 609.3671 | 618.7000 | 0.1772 | 0.5434 |
| Tb927.10.1940 | 59.0866 | 55.2454 | 73.1407 | 37.7778 | 41.7375 | 37.5100 | 0.6760 | 0.7467 |
| Tb927.10.1950 | 2.4619 | 50.4414 | 29.7980 | 28.2339 | 15.0255 | 26.3001 | 0.2522 | 0.0734 |
| Tb927.10.1960 | 73.8583 | 55.2454 | 27.0891 | 29.0292 | 61.4376 | 40.0969 | 0.2621 | 0.1314 |
| Tb927.10.1980 | 253.5800 | 165.7361 | 176.0794 | 221.0993 | 185.9822 | 254.8096 | -0.1510 | 0.1678 |
| Tb927.10.1990 | 347.1338 | 393.9234 | 409.0459 | 326.8770 | 319.5421 | 278.0917 | 0.3137 | 0.8482 |
| Tb927.10.200 | 46.7769 | 33.6276 | 24.3802 | 88.2807 | 42.7392 | 53.8937 | -0.8138 | 0.6793 |
| Tb927.10.2000 | 327.4383 | 360.2958 | 379.2479 | 326.8770 | 367.6237 | 366.9085 | 0.0065 | 0.0081 |
| Tb927.10.2010 | 256.0420 | 338.6780 | 346.7409 | 474.8068 | 487.1598 | 496.2535 | -0.6326 | 3.0228 |
| Tb927.10.2020 | 329.9002 | 317.0603 | 354.8677 | 451.3448 | 467.7936 | 475.9894 | -0.4791 | 2.1440 |
| Tb927.10.2030 | 960.1574 | 965.5927 | 902.0682 | 678.0114 | 686.4980 | 736.8351 | 0.4293 | 3.2341 |
| Tb927.10.2050 | 568.7086 | 312.2563 | 333.1964 | 272.3975 | 301.8454 | 262.5703 | 0.5375 | 1.2217 |
| Tb927.10.2060 | 152.6404 | 103.2848 | 203.1685 | 95.0409 | 112.5242 | 131.0696 | 0.4351 | 0.5463 |
| Tb927.10.2080 | 44.3150 | 64.8532 | 48.7604 | 93.8479 | 94.4936 | 69.8463 | -0.7076 | 0.8619 |
| Tb927.10.2130 | 120.6352 | 84.0690 | 70.4318 | 136.3976 | 169.2872 | 122.8777 | -0.6370 | 0.9798 |
| Tb927.10.2220 | 352.0577 | 403.5313 | 381.9568 | 202.4093 | 257.4367 | 385.0168 | 0.4300 | 0.7749 |
| Tb927.10.2230 | 17.2336 | 14.4118 | 59.5961 | 19.8830 | 21.0357 | 19.8329 | 0.5740 | 0.2654 |
| Tb927.10.2240 | 7.3858 | 14.4118 | 13.5446 | 33.0058 | 55.7613 | 39.6658 | -1.8651 | 1.7806 |
| Tb927.10.2250 | 371.7533 | 211.3735 | 289.8537 | 192.8654 | 224.7146 | 197.8978 | 0.5031 | 1.0873 |
| Tb927.10.230 | 34.4672 | 21.6177 | 35.2159 | 219.9063 | 156.2651 | 153.4893 | -2.5425 | 9.3877 |
| Tb927.10.2330 | 999.5485 | 778.2389 | 717.8621 | 735.2745 | 796.3510 | 835.5684 | 0.0774 | 0.1420 |
| Tb927.10.2340 | 105.8635 | 88.8730 | 178.7883 | 156.6783 | 188.3195 | 195.7420 | -0.5405 | 0.8100 |
| Tb927.10.2360 | 517.0078 | 374.7076 | 430.7172 | 262.4560 | 211.0247 | 225.4914 | 0.9202 | 5.0669 |
| Tb927.10.2370 | 657.3385 | 641.3265 | 704.3175 | 756.7482 | 893.1820 | 740.7154 | -0.2567 | 0.9099 |
| Tb927.10.2380 | 44.3150 | 24.0197 | 21.6713 | 51.6959 | 53.0901 | 43.5461 | -0.7171 | 0.5661 |
| Tb927.10.240 | 381.6010 | 458.7766 | 606.7966 | 688.7482 | 750.9406 | 601.0229 | -0.4989 | 1.6770 |
| Tb927.10.2410 | 233.8845 | 160.9321 | 216.7131 | 221.0993 | 149.2532 | 181.9452 | 0.1464 | 0.1556 |
| Tb927.10.2440 | 485.0026 | 470.7865 | 555.3273 | 533.6606 | 560.2839 | 524.7094 | -0.1013 | 0.2154 |
| Tb927.10.2480 | 56.6247 | 91.2749 | 127.3189 | 52.0935 | 72.4563 | 36.2166 | 0.7694 | 0.8030 |

| | | | | | | | | |
|---|---|---|---|---|---|---|---|---|
| Tb927.10.2520 | 406.2204 | 216.1775 | 216.7131 | 167.0175 | 206.3501 | 233.2521 | 0.4695 | 0.7290 |
| Tb927.10.2530 | 265.8897 | 225.7854 | 243.8022 | 332.4443 | 257.1028 | 266.0195 | -0.2181 | 0.3655 |
| Tb927.10.2540 | 76.3202 | 93.6769 | 241.0933 | 186.5028 | 257.7706 | 165.1304 | -0.5750 | 0.5850 |
| Tb927.10.2550 | 184.6457 | 206.5696 | 205.8774 | 243.7660 | 166.6160 | 138.8303 | 0.1202 | 0.1101 |
| Tb927.10.2560 | 140.3307 | 91.2749 | 59.5961 | 92.6549 | 59.7681 | 78.4693 | 0.3398 | 0.2778 |
| Tb927.10.2580 | 179.7218 | 208.9716 | 203.1685 | 203.2046 | 249.7570 | 237.9947 | -0.2239 | 0.3555 |
| Tb927.10.2590 | 187.1076 | 242.5992 | 238.3844 | 184.9122 | 210.3569 | 200.0535 | 0.1653 | 0.2352 |
| Tb927.10.2620 | 24.6194 | 43.2355 | 46.0515 | 44.9357 | 42.0714 | 39.2346 | -0.1516 | 0.0746 |
| Tb927.10.2630 | 782.8976 | 886.3276 | 812.6740 | 781.4031 | 782.3272 | 838.5865 | 0.0478 | 0.1035 |
| Tb927.10.2650 | 145.2546 | 62.4513 | 83.9763 | 124.0701 | 94.8275 | 106.0629 | -0.1549 | 0.1077 |
| Tb927.10.2690 | 413.6063 | 427.5510 | 281.7270 | 317.7308 | 277.4707 | 379.4119 | 0.2078 | 0.3251 |
| Tb927.10.2750 | 24.6194 | 19.2158 | 21.6713 | 52.4912 | 59.4342 | 58.2052 | -1.3777 | 1.7032 |
| Tb927.10.2760 | 457.9212 | 552.4535 | 417.1727 | 431.4618 | 425.0544 | 385.0168 | 0.2032 | 0.4681 |
| Tb927.10.2790 | 302.8189 | 232.9913 | 203.1685 | 146.7368 | 149.9210 | 161.2500 | 0.6928 | 2.0578 |
| Tb927.10.280 | 56.6247 | 69.6572 | 75.8496 | 145.5438 | 90.4868 | 118.5662 | -0.8120 | 1.2448 |
| Tb927.10.2840 | 4.9239 | 26.4217 | 27.0891 | 1.9883 | 2.0034 | 0.4311 | 3.7035 | 2.6011 |
| Tb927.10.2860 | 113.2493 | 117.6966 | 208.5863 | 154.6900 | 124.8785 | 84.9365 | 0.2651 | 0.2301 |
| Tb927.10.2870 | 226.4987 | 249.8051 | 167.9526 | 131.2280 | 152.5922 | 180.2206 | 0.4769 | 0.8943 |
| Tb927.10.2880 | 120.6352 | 180.1479 | 111.0655 | 29.0292 | 30.3849 | 22.8509 | 2.3238 | 9.5875 |
| Tb927.10.2890 | 613.0236 | 667.7482 | 587.8342 | 763.9061 | 739.5881 | 732.0925 | -0.2575 | 1.0696 |
| Tb927.10.290 | 583.4803 | 720.5916 | 623.0501 | 611.2044 | 497.5107 | 582.0523 | 0.1900 | 0.4739 |
| Tb927.10.2920 | 81.2441 | 105.6868 | 97.5209 | 71.9766 | 107.5157 | 75.0201 | 0.1586 | 0.1199 |
| Tb927.10.2930 | 64.0105 | 129.7065 | 73.1407 | 52.4912 | 43.7409 | 43.5461 | 0.9365 | 1.2956 |
| Tb927.10.2940 | 283.1233 | 273.8248 | 335.9053 | 225.0759 | 252.7621 | 315.1705 | 0.1700 | 0.2481 |
| Tb927.10.2960 | 98.4777 | 81.6670 | 102.9387 | 101.8011 | 67.1139 | 93.5595 | 0.1087 | 0.0768 |
| Tb927.10.2980 | 620.4094 | 377.1096 | 465.9331 | 335.2279 | 316.5370 | 335.8657 | 0.5674 | 1.9047 |
| Tb927.10.300 | 86.1680 | 98.4808 | 37.9248 | 56.0701 | 54.0918 | 53.0314 | 0.4545 | 0.3789 |
| Tb927.10.3030 | 514.5459 | 333.8741 | 392.7925 | 314.9472 | 311.5285 | 354.4052 | 0.3400 | 0.7925 |
| Tb927.10.3040 | 22.1575 | 19.2158 | 40.6337 | 68.0000 | 65.1105 | 81.0562 | -1.3966 | 1.9148 |
| Tb927.10.3100 | 243.7323 | 187.3538 | 78.5585 | 112.9356 | 147.2498 | 109.0809 | 0.4681 | 0.4751 |
| Tb927.10.3110 | 34.4672 | 21.6177 | 89.3941 | 40.9590 | 36.0612 | 38.3723 | 0.3240 | 0.1603 |
| Tb927.10.3120 | 73.8583 | 28.8237 | 51.4694 | 32.6082 | 29.3832 | 37.0789 | 0.6375 | 0.4915 |
| Tb927.10.3140 | 595.7900 | 533.2378 | 514.6936 | 600.4675 | 599.0162 | 593.2622 | -0.1244 | 0.3128 |
| Tb927.10.3150 | 320.0525 | 204.1676 | 151.6992 | 184.9122 | 216.7010 | 243.5997 | 0.0700 | 0.0563 |
| Tb927.10.3170 | 428.3779 | 266.6189 | 344.0320 | 307.7893 | 250.7587 | 296.1999 | 0.2817 | 0.5067 |
| Tb927.10.3180 | 93.5538 | 141.7163 | 151.6992 | 84.7017 | 102.1733 | 118.1351 | 0.3419 | 0.3889 |
| Tb927.10.320 | 39.3911 | 60.0493 | 86.6852 | 50.5029 | 57.4308 | 49.1511 | 0.2383 | 0.1556 |
| Tb927.10.3200 | 51.7008 | 55.2454 | 100.2298 | 125.6608 | 156.5990 | 140.9860 | -1.0399 | 2.0352 |
| Tb927.10.3210 | 164.9501 | 175.3439 | 83.9763 | 179.7426 | 159.2702 | 127.6204 | -0.1325 | 0.1048 |
| Tb927.10.3250 | 29.5433 | 64.8532 | 108.3565 | 425.0992 | 421.0476 | 413.0416 | -2.6475 | 16.0486 |
| Tb927.10.3270 | 64.0105 | 84.0690 | 89.3941 | 61.2397 | 37.3968 | 61.2233 | 0.5719 | 0.5812 |
| Tb927.10.3290 | 278.1995 | 235.3932 | 316.9429 | 301.0291 | 310.1929 | 338.4526 | -0.1959 | 0.3539 |
| Tb927.10.3320 | 4.9239 | 26.4217 | 65.0139 | 57.6608 | 28.0476 | 48.7199 | -0.4900 | 0.2017 |
| Tb927.10.3340 | 467.7690 | 516.4240 | 414.4638 | 396.8653 | 371.9644 | 362.1659 | 0.3083 | 0.9657 |
| Tb927.10.3360 | 51.7008 | 79.2651 | 102.9387 | 105.7777 | 81.8055 | 104.3383 | -0.3236 | 0.2923 |
| Tb927.10.340 | 17.2336 | 7.2059 | 21.6713 | 177.7543 | 188.9873 | 169.0107 | -3.5576 | 13.6077 |
| Tb927.10.3480 | 61.5486 | 16.8138 | 10.8357 | 66.8070 | 59.7681 | 77.6070 | -1.1868 | 0.9888 |
| Tb927.10.350 | 27.0814 | 19.2158 | 18.9624 | 13.5205 | 8.3475 | 8.1918 | 1.1205 | 0.6569 |
| Tb927.10.3500 | 12.3097 | 67.2552 | 100.2298 | 83.9064 | 49.0833 | 53.8937 | -0.0605 | 0.0206 |
| Tb927.10.3520 | 201.8793 | 225.7854 | 143.5724 | 95.0409 | 142.9091 | 125.0335 | 0.6564 | 1.2572 |
| Tb927.10.3540 | 733.6587 | 840.6902 | 950.8286 | 806.4558 | 931.5804 | 872.6473 | -0.0497 | 0.0919 |
| Tb927.10.3560 | 91.0919 | 57.6473 | 108.3565 | 54.4795 | 52.4223 | 63.3790 | 0.5907 | 0.6737 |
| Tb927.10.3580 | 86.1680 | 115.2947 | 113.7744 | 223.0876 | 192.6602 | 151.3336 | -0.8486 | 1.9556 |
| Tb927.10.3620 | 36.9291 | 86.4710 | 75.8496 | 6.7602 | 12.0204 | 4.7426 | 3.0695 | 6.0382 |
| Tb927.10.3640 | 233.8845 | 264.2169 | 260.0557 | 313.7542 | 304.8505 | 310.8590 | -0.2941 | 0.7104 |
| Tb927.10.3650 | 701.6535 | 648.5324 | 758.4958 | 406.4092 | 432.4002 | 452.7073 | 0.7062 | 6.0048 |
| Tb927.10.3680 | 19.6955 | 31.2256 | 16.2535 | 57.6608 | 63.7749 | 37.5100 | -1.2363 | 1.2034 |
| Tb927.10.3690 | 22.1575 | 50.4414 | 51.4694 | 43.3450 | 40.4019 | 45.2707 | -0.0589 | 0.0238 |
| Tb927.10.3700 | 408.6824 | 600.4930 | 539.0738 | 458.9004 | 454.7715 | 574.7228 | 0.0573 | 0.0729 |
| Tb927.10.3710 | 17.2336 | 28.8237 | 37.9248 | 29.8245 | 23.3730 | 6.0361 | 0.4976 | 0.1931 |
| Tb927.10.3760 | 66.4724 | 40.8335 | 37.9248 | 61.6374 | 49.7511 | 48.7199 | -0.1377 | 0.0740 |
| Tb927.10.3770 | 514.5459 | 432.3549 | 522.8203 | 501.0524 | 374.9695 | 410.4547 | 0.1915 | 0.3856 |
| Tb927.10.3780 | 502.2362 | 381.9135 | 552.6183 | 355.9063 | 349.9270 | 313.0148 | 0.4934 | 1.7223 |
| Tb927.10.3800 | 398.8346 | 257.0110 | 173.3705 | 194.0584 | 183.9788 | 159.9566 | 0.6265 | 1.1399 |
| Tb927.10.3810 | 7.3858 | 26.4217 | 29.7980 | 49.7076 | 29.0493 | 57.7741 | -1.1063 | 0.7923 |
| Tb927.10.3850 | 216.6509 | 218.5794 | 94.8120 | 98.6198 | 94.1597 | 85.7988 | 0.9322 | 1.7716 |
| Tb927.10.3860 | 83.7060 | 33.6276 | 67.7228 | 146.7368 | 83.4749 | 119.4285 | -0.9201 | 1.1805 |
| Tb927.10.3880 | 930.6141 | 653.3364 | 579.7075 | 502.2454 | 530.9007 | 444.9466 | 0.5505 | 2.0064 |
| Tb927.10.3900 | 246.1942 | 175.3439 | 89.3941 | 390.1051 | 434.7375 | 375.5315 | -1.2271 | 4.0039 |
| Tb927.10.3910 | 2.4619 | 2.4020 | 5.4178 | 0.3977 | 0.3339 | 1.2934 | 2.3546 | 0.4615 |

| | | | | | | | | |
|---|---|---|---|---|---|---|---|---|
| Tb927.10.3990 | 4.9239 | 2.4020 | 2.7089 | 42.9473 | 27.7137 | 34.4920 | -3.3848 | 2.6728 |
| Tb927.10.4010 | 135.4068 | 177.7459 | 124.6100 | 79.5321 | 94.1597 | 105.2006 | 0.6534 | 1.2156 |
| Tb927.10.4030 | 46.7769 | 2.4020 | 83.9763 | 12.7251 | 37.0629 | 34.4920 | 0.6531 | 0.2406 |
| Tb927.10.4070 | 241.2703 | 266.6189 | 127.3189 | 305.8010 | 224.3807 | 280.6786 | -0.3472 | 0.4687 |
| Tb927.10.4090 | 29.5433 | 50.4414 | 67.7228 | 59.6491 | 65.4444 | 65.9659 | -0.3774 | 0.2833 |
| Tb927.10.4100 | 32.0052 | 115.2947 | 21.6713 | 86.2924 | 70.1190 | 57.7741 | -0.3345 | 0.1642 |
| Tb927.10.4130 | 1203.8897 | 1193.7800 | 1053.7673 | 966.3153 | 986.6739 | 981.2971 | 0.2353 | 1.2286 |
| Tb927.10.4140 | 187.1076 | 160.9321 | 173.3705 | 172.9824 | 142.2413 | 105.6317 | 0.3082 | 0.3948 |
| Tb927.10.4160 | 145.2546 | 76.8631 | 102.9387 | 66.4093 | 85.8122 | 65.9659 | 0.5735 | 0.7104 |
| Tb927.10.4180 | 17.2336 | 7.2059 | 37.9248 | 53.2865 | 62.1054 | 48.7199 | -1.4156 | 1.3077 |
| Tb927.10.4190 | 110.7874 | 124.9025 | 100.2298 | 100.2105 | 96.1631 | 96.5776 | 0.1998 | 0.2083 |
| Tb927.10.4210 | 187.1076 | 55.2454 | 157.1170 | 73.5672 | 114.1937 | 112.0990 | 0.4112 | 0.3311 |
| Tb927.10.4230 | 396.3727 | 698.9738 | 576.9986 | 647.3915 | 598.0145 | 635.5149 | -0.1692 | 0.2889 |
| Tb927.10.4240 | 51.7008 | 57.6473 | 75.8496 | 103.7894 | 163.2770 | 134.5188 | -1.1220 | 2.2426 |
| Tb927.10.4250 | 49.2388 | 69.6572 | 43.3426 | 34.5965 | 43.7409 | 34.4920 | 0.5264 | 0.4411 |
| Tb927.10.4270 | 49.2388 | 33.6276 | 43.3426 | 33.0058 | 69.1173 | 38.8035 | -0.1628 | 0.0760 |
| Tb927.10.4280 | 24.6194 | 43.2355 | 43.3426 | 19.8830 | 26.3781 | 30.6116 | 0.5313 | 0.3338 |
| Tb927.10.4290 | 275.7375 | 309.8544 | 368.4122 | 344.3741 | 431.3985 | 440.2040 | -0.3523 | 0.8541 |
| Tb927.10.430 | 29.5433 | 19.2158 | 18.9624 | 50.9006 | 46.4121 | 51.3068 | -1.1308 | 1.1382 |
| Tb927.10.4310 | 263.4278 | 223.3834 | 151.6992 | 165.0292 | 178.3025 | 187.9813 | 0.2688 | 0.3772 |
| Tb927.10.4350 | 408.6824 | 602.8949 | 536.3649 | 683.1810 | 577.9806 | 580.7589 | -0.2507 | 0.5940 |
| Tb927.10.440 | 14.7717 | 31.2256 | 27.0891 | 19.4854 | 20.7018 | 29.3182 | 0.0734 | 0.0230 |
| Tb927.10.4400 | 81.2441 | 110.4907 | 75.8496 | 77.1462 | 106.8479 | 87.9546 | -0.0212 | 0.0131 |
| Tb927.10.4420 | 61.5486 | 52.8434 | 48.7604 | 66.0117 | 51.0867 | 54.7560 | -0.0728 | 0.0385 |
| Tb927.10.4440 | 54.1627 | 62.4513 | 54.1783 | 156.2806 | 223.0451 | 191.4305 | -1.7395 | 6.5226 |
| Tb927.10.4450 | 125.5590 | 64.8532 | 92.1031 | 174.1754 | 139.9040 | 133.6565 | -0.6652 | 1.0440 |
| Tb927.10.4460 | 86.1680 | 84.0690 | 75.8496 | 29.4269 | 51.7545 | 37.9412 | 1.0451 | 1.5663 |
| Tb927.10.4490 | 157.5643 | 50.4414 | 67.7228 | 43.7427 | 53.0901 | 49.1511 | 0.9183 | 0.9856 |
| Tb927.10.4500 | 364.3674 | 401.1293 | 265.4735 | 92.6549 | 95.4953 | 131.9319 | 1.6913 | 10.3293 |
| Tb927.10.4510 | 1440.2361 | 1527.6541 | 1308.4052 | 1513.4964 | 1595.7071 | 1407.7043 | -0.0782 | 0.2312 |
| Tb927.10.4540 | 32.0052 | 19.2158 | 21.6713 | 63.6257 | 46.0782 | 83.6431 | -1.4046 | 1.6538 |
| Tb927.10.4560 | 46.7769 | 67.2552 | 75.8496 | 67.6023 | 85.8122 | 78.4693 | -0.2920 | 0.2418 |
| Tb927.10.4570 | 46.7769 | 93.6769 | 86.6852 | 77.9415 | 86.1461 | 73.2955 | -0.0655 | 0.0370 |
| Tb927.10.4590 | 182.1837 | 196.9617 | 167.9526 | 217.1227 | 239.0723 | 230.6652 | -0.3267 | 0.6491 |
| Tb927.10.4600 | 83.7060 | 38.4316 | 56.8872 | 52.4912 | 31.3866 | 43.9773 | 0.4867 | 0.3612 |
| Tb927.10.4620 | 110.7874 | 93.6769 | 111.0655 | 143.5555 | 152.9261 | 147.8844 | -0.4958 | 0.8767 |
| Tb927.10.4640 | 206.8031 | 144.1183 | 230.2576 | 180.5379 | 231.7265 | 277.2294 | -0.2491 | 0.3091 |
| Tb927.10.4650 | 251.1181 | 132.1085 | 167.9526 | 149.5204 | 137.9006 | 153.4893 | 0.3226 | 0.4190 |
| Tb927.10.4670 | 142.7926 | 72.0592 | 78.5585 | 85.0994 | 76.7970 | 74.5889 | 0.3128 | 0.2786 |
| Tb927.10.4680 | 187.1076 | 384.3155 | 446.9707 | 242.1753 | 287.4877 | 253.0850 | 0.3776 | 0.5258 |
| Tb927.10.4690 | 238.8084 | 208.9716 | 251.9290 | 101.8011 | 62.4393 | 109.0809 | 1.3580 | 4.9417 |
| Tb927.10.470 | 2033.5642 | 2317.9029 | 2056.0653 | 1812.9348 | 1948.9731 | 1772.8882 | 0.2115 | 1.2595 |
| Tb927.10.4700 | 24.6194 | 62.4513 | 48.7604 | 23.8596 | 30.3849 | 32.3362 | 0.6500 | 0.4686 |
| Tb927.10.4710 | 416.0682 | 192.1578 | 506.5668 | 387.7191 | 458.4444 | 304.8229 | -0.0490 | 0.0334 |
| Tb927.10.4720 | 24.6194 | 43.2355 | 13.5446 | 89.8713 | 56.0952 | 67.6905 | -1.3792 | 1.6023 |
| Tb927.10.4730 | 29.5433 | 9.6079 | 13.5446 | 125.2631 | 103.1750 | 86.2300 | -2.5753 | 5.5462 |
| Tb927.10.4740 | 115.7113 | 144.1183 | 105.6476 | 105.3801 | 157.9346 | 122.0154 | -0.0750 | 0.0567 |
| Tb927.10.4750 | 635.1811 | 658.1403 | 593.2521 | 360.6782 | 377.9746 | 502.2896 | 0.6057 | 2.7404 |
| Tb927.10.4760 | 219.1128 | 249.8051 | 268.1824 | 313.3566 | 322.8811 | 259.9834 | -0.2840 | 0.5623 |
| Tb927.10.4770 | 758.2782 | 617.3068 | 812.6740 | 491.9062 | 504.8565 | 597.5737 | 0.4559 | 1.9630 |
| Tb927.10.4790 | 46.7769 | 33.6276 | 24.3802 | 49.3099 | 49.0833 | 47.4265 | -0.4715 | 0.3399 |
| Tb927.10.4800 | 118.1732 | 136.9124 | 75.8496 | 137.9882 | 129.5531 | 156.5074 | -0.3514 | 0.4276 |
| Tb927.10.4880 | 741.0446 | 684.5620 | 755.7869 | 967.1106 | 856.4530 | 954.5658 | -0.3493 | 1.9020 |
| Tb927.10.4890 | 115.7113 | 139.3144 | 100.2298 | 169.4034 | 130.8887 | 176.7714 | -0.4211 | 0.6146 |
| Tb927.10.4910 | 132.9449 | 160.9321 | 208.5863 | 157.4736 | 155.5973 | 137.9680 | 0.1518 | 0.1642 |
| Tb927.10.4920 | 204.3412 | 305.0504 | 287.1448 | 217.9180 | 262.4452 | 217.7307 | 0.1890 | 0.2700 |
| Tb927.10.4940 | 226.4987 | 232.9913 | 105.6476 | 343.1811 | 283.8148 | 381.9988 | -0.8305 | 1.9679 |
| Tb927.10.4950 | 93.5538 | 55.2454 | 2.7089 | 24.2573 | 44.4087 | 41.8215 | 0.4609 | 0.1719 |
| Tb927.10.4960 | 81.2441 | 57.6473 | 59.5961 | 81.1228 | 69.1173 | 51.7380 | -0.0249 | 0.0132 |
| Tb927.10.4980 | 809.9790 | 1023.2400 | 969.7910 | 1295.9760 | 1293.1939 | 1188.2490 | -0.4308 | 2.9038 |
| Tb927.10.5000 | 34.4672 | 24.0197 | 18.9624 | 49.3099 | 29.3832 | 30.6116 | -0.4922 | 0.2745 |
| Tb927.10.5040 | 123.0971 | 160.9321 | 216.7131 | 165.8245 | 204.3467 | 197.4666 | -0.1852 | 0.2051 |
| Tb927.10.5050 | 465.3071 | 429.9530 | 314.2340 | 699.0874 | 611.0366 | 602.7475 | -0.6583 | 3.1903 |
| Tb927.10.5090 | 14.7717 | 28.8237 | 35.2159 | 14.3158 | 11.6865 | 10.7787 | 1.0950 | 0.7107 |
| Tb927.10.5100 | 17.2336 | 57.6473 | 51.4694 | 42.9473 | 29.7171 | 40.5281 | 0.1582 | 0.0670 |
| Tb927.10.5110 | 2.4619 | 31.2256 | 13.5446 | 21.8713 | 29.0493 | 15.5214 | -0.4886 | 0.1621 |
| Tb927.10.5150 | 204.3412 | 293.0406 | 241.0933 | 631.4851 | 604.0247 | 566.5309 | -1.2859 | 11.7478 |
| Tb927.10.5200 | 137.8688 | 141.7163 | 148.9902 | 167.8128 | 141.9074 | 157.3697 | -0.1243 | 0.1336 |
| Tb927.10.5210 | 14.7717 | 50.4414 | 24.3802 | 27.4386 | 31.3866 | 27.1624 | 0.0637 | 0.0207 |
| Tb927.10.5250 | 211.7270 | 182.5499 | 205.8774 | 122.0818 | 125.2124 | 134.0876 | 0.6537 | 1.8694 |

| | | | | | | | | |
|---|---|---|---|---|---|---|---|---|
| Tb927.10.5280 | 361.9055 | 343.4820 | 322.3607 | 264.0467 | 278.4724 | 337.1592 | 0.2259 | 0.4503 |
| Tb927.10.5290 | 51.7008 | 67.2552 | 48.7604 | 47.3216 | 61.7715 | 37.0789 | 0.1986 | 0.1173 |
| Tb927.10.5310 | 113.2493 | 88.8730 | 197.7507 | 114.9239 | 96.4970 | 112.5301 | 0.2983 | 0.2839 |
| Tb927.10.5340 | 2.4619 | 24.0197 | 16.2535 | 6.7602 | 0.6678 | 1.7246 | 2.2292 | 0.8348 |
| Tb927.10.5380 | 68.9344 | 28.8237 | 27.0891 | 31.8129 | 31.3866 | 28.8870 | 0.4423 | 0.2566 |
| Tb927.10.540 | 39.3911 | 33.6276 | 24.3802 | 94.2456 | 105.8462 | 109.0809 | -1.6601 | 3.7047 |
| Tb927.10.5400 | 100.9396 | 36.0296 | 62.3050 | 66.0117 | 41.0697 | 60.3610 | 0.2518 | 0.1464 |
| Tb927.10.5420 | 27.0814 | 24.0197 | 54.1783 | 38.9707 | 58.0986 | 36.6477 | -0.3564 | 0.1966 |
| Tb927.10.5430 | 150.1785 | 305.0504 | 151.6992 | 172.1871 | 192.3263 | 156.5074 | 0.2230 | 0.2210 |
| Tb927.10.5440 | 199.4173 | 196.9617 | 192.3329 | 204.3976 | 254.0977 | 262.1391 | -0.2914 | 0.5150 |
| Tb927.10.5450 | 17.2336 | 93.6769 | 16.2535 | 35.7895 | 52.0884 | 12.9345 | 0.3389 | 0.1115 |
| Tb927.10.5470 | 539.1653 | 415.5411 | 552.6183 | 424.3039 | 390.9967 | 490.6485 | 0.2060 | 0.4368 |
| Tb927.10.5490 | 32.0052 | 57.6473 | 54.1783 | 22.6667 | 12.6882 | 28.4559 | 1.1762 | 1.0919 |
| Tb927.10.550 | 29.5433 | 43.2355 | 48.7604 | 39.7661 | 77.1309 | 55.1872 | -0.5062 | 0.3633 |
| Tb927.10.5510 | 305.2808 | 369.9037 | 422.5905 | 499.8594 | 408.3595 | 479.8698 | -0.3400 | 0.8960 |
| Tb927.10.5520 | 588.4042 | 487.6003 | 639.3036 | 639.8360 | 610.7027 | 563.5129 | -0.0829 | 0.1534 |
| Tb927.10.5540 | 7.3858 | 14.4118 | 13.5446 | 19.0877 | 21.0357 | 24.5755 | -0.8738 | 0.4284 |
| Tb927.10.5570 | 189.5695 | 245.0011 | 135.4457 | 141.1695 | 210.3569 | 172.8911 | 0.1233 | 0.1092 |
| Tb927.10.5590 | 337.2861 | 465.9825 | 403.6281 | 209.5672 | 237.0689 | 257.3965 | 0.7782 | 3.5777 |
| Tb927.10.5620 | 83.7060 | 72.0592 | 100.2298 | 97.4269 | 94.4936 | 97.0087 | -0.1782 | 0.1570 |
| Tb927.10.5650 | 177.2598 | 88.8730 | 181.4972 | 58.0585 | 79.4682 | 72.4332 | 1.0885 | 2.2105 |
| Tb927.10.5720 | 93.5538 | 43.2355 | 83.9763 | 121.2865 | 110.8547 | 74.1578 | -0.4765 | 0.4467 |
| Tb927.10.5740 | 12.3097 | 4.8039 | 18.9624 | 15.5088 | 25.7103 | 26.7313 | -0.9278 | 0.4320 |
| Tb927.10.5750 | 288.0472 | 293.0406 | 295.2716 | 150.7134 | 197.6687 | 187.5502 | 0.7088 | 2.5976 |
| Tb927.10.5770 | 630.2572 | 598.0910 | 617.6323 | 583.7658 | 571.6365 | 516.0864 | 0.1427 | 0.3784 |
| Tb927.10.5790 | 64.0105 | 72.0592 | 83.9763 | 11.1345 | 6.3441 | 9.0541 | 3.0570 | 8.8957 |
| Tb927.10.580 | 238.8084 | 220.9814 | 216.7131 | 203.9999 | 171.6245 | 178.4960 | 0.2888 | 0.5335 |
| Tb927.10.5800 | 83.7060 | 52.8434 | 75.8496 | 66.8070 | 43.7409 | 46.9953 | 0.4299 | 0.3700 |
| Tb927.10.5810 | 288.0472 | 172.9420 | 140.8635 | 168.2104 | 137.5667 | 154.3516 | 0.3903 | 0.5156 |
| Tb927.10.5820 | 221.5748 | 122.5006 | 132.7368 | 157.0759 | 164.2787 | 184.9633 | -0.0850 | 0.0698 |
| Tb927.10.5860 | 1026.6299 | 1066.4755 | 921.0306 | 125.6608 | 194.6636 | 184.5321 | 2.5774 | 46.1549 |
| Tb927.10.5880 | 81.2441 | 64.8532 | 73.1407 | 231.0408 | 151.2566 | 127.6204 | -1.2183 | 2.7331 |
| Tb927.10.5890 | 366.8294 | 427.5510 | 471.3509 | 410.3858 | 361.6135 | 341.4707 | 0.1834 | 0.3729 |
| Tb927.10.590 | 12.3097 | 14.4118 | 8.1267 | 31.8129 | 11.3526 | 23.7132 | -0.9314 | 0.4207 |
| Tb927.10.5910 | 393.9107 | 307.4524 | 541.7827 | 246.9473 | 257.1028 | 230.2340 | 0.7561 | 2.6456 |
| Tb927.10.5960 | 78.7821 | 72.0592 | 143.5724 | 93.0526 | 71.7885 | 108.2186 | 0.1037 | 0.0639 |
| Tb927.10.5970 | 295.4331 | 429.9530 | 381.9568 | 298.6431 | 246.4181 | 292.7508 | 0.4031 | 1.0081 |
| Tb927.10.5980 | 140.3307 | 132.1085 | 111.0655 | 105.3801 | 153.9278 | 139.2614 | -0.0542 | 0.0397 |
| Tb927.10.5990 | 100.9396 | 84.0690 | 54.1783 | 196.8420 | 157.6007 | 201.7781 | -1.2107 | 3.3605 |
| Tb927.10.6010 | 7.3858 | 14.4118 | 10.8357 | 9.9415 | 15.6933 | 28.4559 | -0.7255 | 0.2699 |
| Tb927.10.6020 | 86.1680 | 79.2651 | 111.0655 | 44.1403 | 66.7800 | 38.3723 | 0.8832 | 1.2232 |
| Tb927.10.6030 | 29.5433 | 14.4118 | 16.2535 | 33.0058 | 61.4376 | 36.6477 | -1.1221 | 0.8685 |
| Tb927.10.6080 | 7.3858 | 4.8039 | 8.1267 | 31.0175 | 35.3934 | 28.8870 | -2.2384 | 1.8109 |
| Tb927.10.6090 | 81.2441 | 67.2552 | 40.6337 | 84.3041 | 59.4342 | 66.8282 | -0.1487 | 0.0908 |
| Tb927.10.610 | 105.8635 | 38.4316 | 108.3565 | 101.8011 | 74.4597 | 44.4084 | 0.1910 | 0.0996 |
| Tb927.10.6120 | 17.2336 | 7.2059 | 10.8357 | 28.6316 | 18.0306 | 20.6952 | -0.9329 | 0.4577 |
| Tb927.10.6200 | 145.2546 | 247.4031 | 157.1170 | 214.7367 | 162.2753 | 207.8142 | -0.0858 | 0.0736 |
| Tb927.10.6210 | 231.4226 | 220.9814 | 214.0042 | 178.1520 | 186.6500 | 234.9767 | 0.1533 | 0.2032 |
| Tb927.10.6220 | 302.8189 | 269.0209 | 341.3231 | 244.9589 | 222.7112 | 226.7848 | 0.3930 | 1.0538 |
| Tb927.10.6230 | 775.5118 | 574.0713 | 725.9888 | 597.6839 | 668.4674 | 547.1292 | 0.1935 | 0.4638 |
| Tb927.10.6240 | 108.3255 | 72.0592 | 138.1546 | 76.7485 | 99.1682 | 110.8055 | 0.1472 | 0.1079 |
| Tb927.10.6260 | 24.6194 | 62.4513 | 40.6337 | 4.7719 | 16.6950 | 12.5033 | 1.9079 | 1.7841 |
| Tb927.10.630 | 224.0367 | 225.7854 | 216.7131 | 256.0934 | 282.1453 | 230.6652 | -0.2065 | 0.3492 |
| Tb927.10.6300 | 347.1338 | 357.8938 | 465.9331 | 229.0525 | 226.3841 | 274.2113 | 0.6808 | 2.7004 |
| Tb927.10.6310 | 64.0105 | 74.4611 | 24.3802 | 77.9415 | 55.0935 | 73.2955 | -0.3319 | 0.2158 |
| Tb927.10.6320 | 22.1575 | 19.2158 | 35.2159 | 126.8537 | 121.8734 | 130.2073 | -2.3190 | 6.8854 |
| Tb927.10.6360 | 9.8478 | 28.8237 | 5.4178 | 1.1930 | 1.3356 | 0.8623 | 3.7008 | 2.2679 |
| Tb927.10.6370 | 59.0866 | 64.8532 | 48.7604 | 5.1696 | 4.3407 | 4.7426 | 3.6037 | 9.6280 |
| Tb927.10.6380 | 777.9737 | 480.3944 | 723.2799 | 650.5728 | 682.1573 | 626.8919 | 0.0146 | 0.0159 |
| Tb927.10.640 | 278.1995 | 297.8445 | 322.3607 | 258.0817 | 252.7621 | 251.7915 | 0.2351 | 0.5067 |
| Tb927.10.6400 | 226.4987 | 151.3242 | 227.5487 | 245.7543 | 217.3688 | 240.5816 | -0.2195 | 0.3191 |
| Tb927.10.6410 | 27.0814 | 110.4907 | 89.3941 | 67.2046 | 78.1326 | 57.3429 | 0.1619 | 0.0819 |
| Tb927.10.6415 | 73.8583 | 67.2552 | 67.7228 | 58.8538 | 79.1343 | 42.2527 | 0.2101 | 0.1379 |
| Tb927.10.6440 | 132.9449 | 100.8828 | 70.4318 | 46.1286 | 31.3866 | 31.4739 | 1.4849 | 3.0729 |
| Tb927.10.6450 | 342.2100 | 305.0504 | 376.5390 | 203.2046 | 251.7604 | 278.5228 | 0.4798 | 1.3083 |
| Tb927.10.6460 | 590.8661 | 634.1206 | 766.6225 | 536.0465 | 471.8004 | 535.0570 | 0.3669 | 1.4136 |
| Tb927.10.6480 | 110.7874 | 192.1578 | 254.6379 | 264.0467 | 281.4775 | 279.8163 | -0.5699 | 1.0489 |
| Tb927.10.650 | 228.9606 | 199.3637 | 276.3092 | 334.4326 | 327.5557 | 299.2180 | -0.4517 | 1.2278 |
| Tb927.10.6510 | 172.3359 | 180.1479 | 243.8022 | 233.8244 | 238.4045 | 277.2294 | -0.3332 | 0.6040 |
| Tb927.10.6520 | 199.4173 | 100.8828 | 127.3189 | 122.4795 | 108.8513 | 143.1418 | 0.1927 | 0.1731 |

| | | | | | | | | |
|---|---|---|---|---|---|---|---|---|
| Tb927.10.6530 | 265.8897 | 84.0690 | 108.3565 | 14.3158 | 49.4172 | 32.3362 | 2.2521 | 3.9396 |
| Tb927.10.6540 | 256.0420 | 307.4524 | 392.7925 | 330.4560 | 346.2541 | 281.9720 | -0.0070 | 0.0070 |
| Tb927.10.6550 | 34.4672 | 26.4217 | 37.9248 | 14.3158 | 16.6950 | 40.0969 | 0.4759 | 0.2247 |
| Tb927.10.6570 | 93.5538 | 129.7065 | 162.5348 | 204.3976 | 172.9601 | 189.2748 | -0.5584 | 1.0332 |
| Tb927.10.660 | 12.3097 | 21.6177 | 13.5446 | 32.6082 | 21.3696 | 25.0067 | -0.7289 | 0.3820 |
| Tb927.10.6640 | 152.6404 | 172.9420 | 143.5724 | 153.4970 | 150.5888 | 163.8369 | 0.0060 | 0.0053 |
| Tb927.10.6650 | 51.7008 | 38.4316 | 51.4694 | 102.1988 | 82.1394 | 111.6678 | -1.0656 | 1.7935 |
| Tb927.10.6680 | 236.3464 | 269.0209 | 238.3844 | 128.4444 | 185.3144 | 185.3944 | 0.5757 | 1.3521 |
| Tb927.10.6710 | 14.7717 | 24.0197 | 16.2535 | 1.5906 | 8.0136 | 3.4492 | 2.0663 | 1.1546 |
| Tb927.10.6730 | 2.4619 | 4.8039 | 8.1267 | 1.5906 | 3.0051 | 6.8984 | 0.4166 | 0.0707 |
| Tb927.10.680 | 955.2335 | 855.1020 | 869.5612 | 697.0991 | 719.5541 | 724.3318 | 0.3241 | 1.8702 |
| Tb927.10.6800 | 211.7270 | 136.9124 | 205.8774 | 134.4093 | 170.2889 | 118.1351 | 0.3878 | 0.5488 |
| Tb927.10.6820 | 452.9973 | 624.5127 | 381.9568 | 355.5086 | 436.4070 | 351.8183 | 0.3534 | 0.7765 |
| Tb927.10.6850 | 679.4960 | 840.6902 | 809.9651 | 774.6429 | 862.4632 | 838.5865 | -0.0878 | 0.2016 |
| Tb927.10.6860 | 59.0866 | 21.6177 | 8.1267 | 89.0760 | 75.4614 | 74.5889 | -1.4185 | 1.4432 |
| Tb927.10.6870 | 278.1995 | 389.1194 | 446.9707 | 386.9238 | 502.5192 | 432.4433 | -0.2489 | 0.4503 |
| Tb927.10.6880 | 61.5486 | 64.8532 | 78.5585 | 60.4444 | 56.4291 | 66.3971 | 0.1595 | 0.1115 |
| Tb927.10.690 | 66.4724 | 98.4808 | 10.8357 | 103.3918 | 130.2209 | 91.8349 | -0.8797 | 0.7141 |
| Tb927.10.6900 | 56.6247 | 72.0592 | 37.9248 | 34.1988 | 28.0476 | 23.2821 | 0.9664 | 1.0224 |
| Tb927.10.6920 | 228.9606 | 151.3242 | 227.5487 | 289.0993 | 262.1113 | 262.5703 | -0.4237 | 0.9027 |
| Tb927.10.6940 | 68.9344 | 62.4513 | 65.0139 | 46.1286 | 58.0986 | 45.7019 | 0.3879 | 0.3467 |
| Tb927.10.6960 | 679.4960 | 410.7372 | 460.5153 | 460.4910 | 521.2176 | 491.9420 | 0.0739 | 0.0942 |
| Tb927.10.6970 | 76.3202 | 45.6375 | 40.6337 | 44.1403 | 61.1037 | 47.4265 | 0.0926 | 0.0457 |
| Tb927.10.700 | 64.0105 | 136.9124 | 21.6713 | 75.9532 | 94.8275 | 72.8643 | -0.1235 | 0.0526 |
| Tb927.10.7030 | 206.8031 | 120.0986 | 208.5863 | 124.8654 | 150.2549 | 128.0515 | 0.4059 | 0.5817 |
| Tb927.10.7050 | 391.4488 | 326.6682 | 249.2200 | 260.4677 | 309.5251 | 284.9901 | 0.1804 | 0.2780 |
| Tb927.10.7060 | 174.7979 | 192.1578 | 130.0278 | 95.4386 | 131.2226 | 81.0562 | 0.6922 | 1.2259 |
| Tb927.10.7070 | 46.7769 | 19.2158 | 54.1783 | 19.0877 | 16.3611 | 29.7493 | 0.8796 | 0.6040 |
| Tb927.10.7090 | 137.8688 | 177.7459 | 178.7883 | 101.0058 | 104.8445 | 88.3857 | 0.7469 | 1.8275 |
| Tb927.10.7110 | 1093.1023 | 1133.7307 | 1294.8606 | 976.2568 | 967.6416 | 1035.1908 | 0.2403 | 1.1697 |
| Tb927.10.7130 | 194.4934 | 180.1479 | 130.0278 | 77.9415 | 85.4783 | 56.4806 | 1.1989 | 3.3821 |
| Tb927.10.7150 | 595.7900 | 595.6890 | 788.2938 | 562.6898 | 568.6314 | 634.2214 | 0.1632 | 0.3735 |
| Tb927.10.7170 | 135.4068 | 105.6868 | 89.3941 | 165.0292 | 139.2362 | 131.0696 | -0.3947 | 0.5362 |
| Tb927.10.7190 | 86.1680 | 76.8631 | 62.3050 | 127.2514 | 95.1614 | 144.4352 | -0.6988 | 1.0440 |
| Tb927.10.720 | 226.4987 | 228.1873 | 165.2437 | 161.0526 | 179.3042 | 163.4058 | 0.3021 | 0.5022 |
| Tb927.10.7205 | 54.1627 | 124.9025 | 151.6992 | 90.6666 | 76.1292 | 78.0381 | 0.4308 | 0.3959 |
| Tb927.10.7210 | 49.2388 | 50.4414 | 29.7980 | 41.3567 | 42.7392 | 46.1330 | -0.0021 | 0.0009 |
| Tb927.10.7220 | 519.4698 | 441.9628 | 398.2103 | 425.8945 | 471.1326 | 416.4908 | 0.0508 | 0.0737 |
| Tb927.10.7240 | 775.5118 | 679.7580 | 642.0125 | 684.7716 | 624.3926 | 641.9821 | 0.1053 | 0.2505 |
| Tb927.10.7280 | 61.5486 | 72.0592 | 146.2813 | 50.9006 | 66.4461 | 77.1758 | 0.5189 | 0.4675 |
| Tb927.10.7290 | 19.6955 | 19.2158 | 46.0515 | 38.1754 | 26.0442 | 32.7674 | -0.2010 | 0.0823 |
| Tb927.10.730 | 211.7270 | 177.7459 | 162.5348 | 169.8011 | 213.0281 | 150.9024 | 0.0487 | 0.0407 |
| Tb927.10.7300 | 24.6194 | 48.0394 | 37.9248 | 41.3567 | 71.7885 | 59.0675 | -0.6392 | 0.5016 |
| Tb927.10.7310 | 9.8478 | 74.4611 | 73.1407 | 51.2982 | 69.7851 | 38.3723 | -0.0219 | 0.0073 |
| Tb927.10.7320 | 86.1680 | 62.4513 | 94.8120 | 75.5555 | 65.4444 | 69.8463 | 0.2042 | 0.1648 |
| Tb927.10.7360 | 105.8635 | 62.4513 | 75.8496 | 159.8596 | 96.8309 | 167.7173 | -0.7962 | 1.1729 |
| Tb927.10.7375 | 86.1680 | 146.5203 | 138.1546 | 39.7661 | 40.0680 | 53.0314 | 1.4819 | 3.8670 |
| Tb927.10.7390 | 12.3097 | 24.0197 | 56.8872 | 68.0000 | 92.4902 | 72.0020 | -1.3341 | 1.4534 |
| Tb927.10.7400 | 1181.7322 | 1049.6617 | 1175.6684 | 1118.2217 | 1181.0036 | 1163.2423 | -0.0241 | 0.0529 |
| Tb927.10.7410 | 315.1286 | 331.4721 | 316.9429 | 242.1753 | 258.1045 | 346.6445 | 0.1872 | 0.2931 |
| Tb927.10.7470 | 24.6194 | 14.4118 | 10.8357 | 19.4854 | 14.3577 | 34.9231 | -0.4555 | 0.1750 |
| Tb927.10.7490 | 36.9291 | 14.4118 | 37.9248 | 20.6784 | 21.0357 | 21.5575 | 0.4908 | 0.2530 |
| Tb927.10.7500 | 312.6666 | 379.5116 | 430.7172 | 550.3623 | 607.3637 | 479.8698 | -0.5468 | 2.1251 |
| Tb927.10.7510 | 160.0262 | 163.3341 | 135.4457 | 295.4618 | 293.4979 | 261.2768 | -0.8877 | 3.7038 |
| Tb927.10.7520 | 157.5643 | 38.4316 | 92.1031 | 81.5204 | 67.7817 | 107.7875 | 0.1644 | 0.0865 |
| Tb927.10.7540 | 150.1785 | 127.3045 | 157.1170 | 158.2689 | 146.2481 | 135.8122 | -0.0210 | 0.0159 |
| Tb927.10.7550 | 105.8635 | 28.8237 | 16.2535 | 44.1403 | 24.7086 | 65.9659 | 0.1688 | 0.0568 |
| Tb927.10.7560 | 9.8478 | 21.6177 | 21.6713 | 47.3216 | 35.0595 | 23.2821 | -0.9956 | 0.6379 |
| Tb927.10.7590 | 64.0105 | 60.0493 | 78.5585 | 91.4619 | 75.4614 | 91.4038 | -0.3530 | 0.3491 |
| Tb927.10.7620 | 110.7874 | 158.5301 | 176.0794 | 117.7075 | 157.2668 | 162.9746 | 0.0221 | 0.0151 |
| Tb927.10.7660 | 51.7008 | 62.4513 | 27.0891 | 32.6082 | 28.0476 | 28.0247 | 0.6785 | 0.5343 |
| Tb927.10.7670 | 1504.2466 | 1498.8305 | 1354.4567 | 1744.1395 | 1683.8567 | 1600.8594 | -0.2059 | 1.1624 |
| Tb927.10.7675 | 3774.1572 | 3956.0477 | 4095.8772 | 5044.3251 | 4899.6456 | 5117.3176 | -0.3492 | 6.1848 |
| Tb927.10.7690 | 68.9344 | 76.8631 | 27.0891 | 27.0409 | 27.7137 | 33.6297 | 0.9757 | 0.9488 |
| Tb927.10.7700 | 558.8609 | 504.4141 | 639.3036 | 559.9062 | 491.8344 | 522.9848 | 0.1109 | 0.2278 |
| Tb927.10.7720 | 19.6955 | 9.6079 | 24.3802 | 36.1871 | 50.7528 | 41.8215 | -1.2734 | 1.0986 |
| Tb927.10.7740 | 509.6220 | 389.1194 | 539.0738 | 387.7191 | 347.9236 | 401.8317 | 0.3366 | 0.9448 |
| Tb927.10.7750 | 22.1575 | 45.6375 | 32.5070 | 36.9824 | 36.3951 | 36.2166 | -0.1258 | 0.0558 |
| Tb927.10.7760 | 140.3307 | 86.4710 | 67.7228 | 102.1988 | 89.1512 | 102.6137 | 0.0070 | 0.0044 |
| Tb927.10.7770 | 145.2546 | 148.9223 | 284.4359 | 177.3566 | 183.3110 | 241.4439 | -0.0619 | 0.0443 |

| | | | | | | | | |
|---|---|---|---|---|---|---|---|---|
| Tb927.10.7780 | 64.0105 | 43.2355 | 92.1031 | 137.5906 | 117.8666 | 165.1304 | -1.0845 | 2.0706 |
| Tb927.10.7790 | 196.9554 | 453.9727 | 200.4596 | 387.7191 | 376.3051 | 384.1545 | -0.4283 | 0.6060 |
| Tb927.10.7840 | 118.1732 | 223.3834 | 249.2200 | 167.0175 | 158.9363 | 179.3583 | 0.2234 | 0.2396 |
| Tb927.10.7850 | 2.4619 | 7.2059 | 2.7089 | 13.9181 | 10.0170 | 6.0361 | -1.2648 | 0.3683 |
| Tb927.10.7870 | 14.7717 | 45.6375 | 13.5446 | 59.2514 | 39.7341 | 39.2346 | -0.8914 | 0.5926 |
| Tb927.10.7880 | 44.3150 | 69.6572 | 43.3426 | 22.6667 | 28.3815 | 31.4739 | 0.9346 | 0.9691 |
| Tb927.10.7890 | 66.4724 | 84.0690 | 18.9624 | 73.5672 | 58.4325 | 60.3610 | -0.1734 | 0.0844 |
| Tb927.10.790 | 317.5905 | 232.9913 | 197.7507 | 236.2104 | 266.4520 | 212.5569 | 0.0668 | 0.0661 |
| Tb927.10.7940 | 17.2336 | 43.2355 | 35.2159 | 66.0117 | 47.4138 | 43.5461 | -0.7143 | 0.5434 |
| Tb927.10.7960 | 174.7979 | 153.7262 | 167.9526 | 134.4093 | 148.5854 | 118.1351 | 0.3060 | 0.4610 |
| Tb927.10.7980 | 78.7821 | 98.4808 | 97.5209 | 239.3917 | 144.5786 | 167.2861 | -1.0046 | 2.2779 |
| Tb927.10.7990 | 34.4672 | 16.8138 | 13.5446 | 39.7661 | 30.7188 | 29.7493 | -0.6229 | 0.3493 |
| Tb927.10.800 | 979.8530 | 931.9651 | 866.8523 | 1010.4557 | 987.6756 | 907.1393 | -0.0636 | 0.1556 |
| Tb927.10.8010 | 44.3150 | 76.8631 | 46.0515 | 100.2105 | 54.0918 | 46.5642 | -0.2609 | 0.1498 |
| Tb927.10.8020 | 386.5249 | 276.2268 | 306.1072 | 206.3859 | 275.4673 | 338.0215 | 0.2414 | 0.3445 |
| Tb927.10.8030 | 78.7821 | 62.4513 | 46.0515 | 105.7777 | 91.8224 | 96.1464 | -0.6442 | 0.8495 |
| Tb927.10.8040 | 317.5905 | 607.6989 | 474.0599 | 535.6489 | 471.8004 | 592.8310 | -0.1928 | 0.2848 |
| Tb927.10.8050 | 36.9291 | 31.2256 | 21.6713 | 25.8479 | 29.7171 | 32.3362 | 0.0364 | 0.0140 |
| Tb927.10.8090 | 1147.2650 | 1215.3978 | 1321.9498 | 1276.8883 | 1235.7632 | 1243.0050 | -0.0285 | 0.0666 |
| Tb927.10.810 | 110.7874 | 115.2947 | 43.3426 | 151.1110 | 179.6381 | 142.2795 | -0.8047 | 1.2158 |
| Tb927.10.8100 | 54.1627 | 43.2355 | 29.7980 | 9.1462 | 7.0119 | 10.3476 | 2.2710 | 3.3066 |
| Tb927.10.8115 | 29.5433 | 62.4513 | 65.0139 | 106.5730 | 79.8021 | 69.8463 | -0.7097 | 0.7354 |
| Tb927.10.8120 | 1137.4172 | 1114.5150 | 1037.5139 | 761.1224 | 870.1429 | 720.0203 | 0.4843 | 3.5308 |
| Tb927.10.8130 | 46.7769 | 7.2059 | 46.0515 | 24.2573 | 20.0340 | 38.8035 | 0.2637 | 0.0943 |
| Tb927.10.8150 | 155.1024 | 81.6670 | 157.1170 | 252.1168 | 252.4282 | 203.9339 | -0.8515 | 2.0185 |
| Tb927.10.8160 | 194.4934 | 269.0209 | 330.4874 | 539.2278 | 454.1037 | 583.7769 | -0.9928 | 4.8278 |
| Tb927.10.8170 | 64.0105 | 81.6670 | 167.9526 | 185.3099 | 153.5939 | 189.2748 | -0.7596 | 1.1173 |
| Tb927.10.8190 | 36.9291 | 9.6079 | 70.4318 | 58.8538 | 25.3764 | 26.3001 | 0.0733 | 0.0208 |
| Tb927.10.8200 | 211.7270 | 136.9124 | 186.9150 | 253.7075 | 182.6432 | 218.5930 | -0.2911 | 0.4092 |
| Tb927.10.8210 | 120.6352 | 146.5203 | 176.0794 | 141.9648 | 165.6143 | 202.6404 | -0.2052 | 0.2278 |
| Tb927.10.8230 | 418.5302 | 393.9234 | 344.0320 | 440.6080 | 428.3934 | 416.0596 | -0.1504 | 0.3223 |
| Tb927.10.8260 | 36.9291 | 26.4217 | 32.5070 | 59.6491 | 36.7290 | 51.3068 | -0.6233 | 0.4730 |
| Tb927.10.8270 | 71.3963 | 50.4414 | 81.2674 | 55.2748 | 62.7732 | 62.9479 | 0.1619 | 0.1088 |
| Tb927.10.8280 | 88.6299 | 88.8730 | 154.4081 | 146.7368 | 164.9465 | 150.4713 | -0.4847 | 0.6934 |
| Tb927.10.8290 | 49.2388 | 88.8730 | 116.4833 | 46.1286 | 63.1071 | 62.0856 | 0.5671 | 0.5474 |
| Tb927.10.8300 | 88.6299 | 124.9025 | 116.4833 | 174.5730 | 176.6330 | 148.7467 | -0.6002 | 1.1653 |
| Tb927.10.8310 | 366.8294 | 355.4918 | 354.8677 | 226.2689 | 233.3960 | 279.3851 | 0.5444 | 2.0109 |
| Tb927.10.8350 | 160.0262 | 232.9913 | 197.7507 | 268.0233 | 249.4231 | 241.8751 | -0.3615 | 0.7217 |
| Tb927.10.8370 | 71.3963 | 55.2454 | 94.8120 | 72.7719 | 65.4444 | 61.2233 | 0.1456 | 0.0982 |
| Tb927.10.8380 | 4.9239 | 62.4513 | 97.5209 | 45.7310 | 25.0425 | 36.6477 | 0.6147 | 0.2708 |
| Tb927.10.8400 | 113.2493 | 76.8631 | 113.7744 | 48.9123 | 23.3730 | 64.2413 | 1.1566 | 1.5186 |
| Tb927.10.8500 | 7.3858 | 12.0099 | 5.4178 | 5.5672 | 8.0136 | 6.8984 | 0.2835 | 0.0636 |
| Tb927.10.8560 | 24.6194 | 43.2355 | 24.3802 | 134.0116 | 129.2192 | 118.5662 | -2.0416 | 5.7486 |
| Tb927.10.8590 | 51.7008 | 50.4414 | 92.1031 | 71.1813 | 68.7834 | 78.0381 | -0.1735 | 0.1145 |
| Tb927.10.8600 | 140.3307 | 84.0690 | 116.4833 | 67.2046 | 71.7885 | 87.9546 | 0.5866 | 0.8170 |
| Tb927.10.8610 | 194.4934 | 148.9223 | 254.6379 | 265.6373 | 262.1113 | 184.5321 | -0.2567 | 0.3223 |
| Tb927.10.8630 | 115.7113 | 110.4907 | 59.5961 | 142.3625 | 168.6194 | 160.3877 | -0.7154 | 1.2518 |
| Tb927.10.8680 | 172.3359 | 110.4907 | 140.8635 | 95.4386 | 95.4953 | 70.7086 | 0.6936 | 1.2221 |
| Tb927.10.8690 | 91.0919 | 52.8434 | 43.3426 | 61.6374 | 71.1207 | 40.9592 | 0.1100 | 0.0555 |
| Tb927.10.8700 | 61.5486 | 88.8730 | 89.3941 | 62.8304 | 79.8021 | 90.9726 | 0.0369 | 0.0206 |
| Tb927.10.8720 | 152.6404 | 389.1194 | 235.6755 | 127.6491 | 218.7044 | 228.9406 | 0.4355 | 0.4751 |
| Tb927.10.8750 | 19.6955 | 21.6177 | 13.5446 | 159.0643 | 170.2889 | 162.5435 | -3.1546 | 12.1978 |
| Tb927.10.8790 | 113.2493 | 163.3341 | 108.3565 | 193.2631 | 142.5752 | 175.9091 | -0.4067 | 0.5801 |
| Tb927.10.880 | 7.3858 | 91.2749 | 70.4318 | 68.7953 | 103.1750 | 60.3610 | -0.4599 | 0.2243 |
| Tb927.10.8810 | 758.2782 | 804.6606 | 1061.8941 | 574.2219 | 640.7537 | 578.1720 | 0.5475 | 2.8978 |
| Tb927.10.8830 | 22.1575 | 9.6079 | 5.4178 | 6.3626 | 16.0272 | 3.0180 | 0.5484 | 0.1402 |
| Tb927.10.8840 | 376.6771 | 281.0307 | 503.8579 | 753.5669 | 725.2304 | 663.5396 | -0.8872 | 4.5683 |
| Tb927.10.8850 | 14.7717 | 50.4414 | 24.3802 | 57.2631 | 63.4410 | 66.3971 | -1.0559 | 1.0142 |
| Tb927.10.8860 | 2.4619 | 7.2059 | 2.7089 | 2.7836 | 0.3339 | 1.2934 | 1.5044 | 0.2852 |
| Tb927.10.8870 | 541.6273 | 598.0910 | 449.6796 | 449.3565 | 427.3917 | 460.0369 | 0.2523 | 0.7104 |
| Tb927.10.8880 | 22.1575 | 55.2454 | 21.6713 | 3.9766 | 9.3492 | 5.6049 | 2.3852 | 2.3164 |
| Tb927.10.8920 | 248.6562 | 290.6386 | 276.3092 | 343.5788 | 350.9287 | 342.7641 | -0.3469 | 0.9832 |
| Tb927.10.8940 | 248.6562 | 158.5301 | 135.4457 | 147.5321 | 121.5395 | 150.4713 | 0.3743 | 0.4985 |
| Tb927.10.8970 | 7.3858 | 9.6079 | 13.5446 | 48.5146 | 25.3764 | 30.6116 | -1.7824 | 1.3880 |
| Tb927.10.8980 | 7.3858 | 28.8237 | 27.0891 | 6.3626 | 8.3475 | 9.9164 | 1.3605 | 0.7508 |
| Tb927.10.8990 | 268.3517 | 341.0800 | 325.0696 | 208.3742 | 271.7944 | 272.0556 | 0.3126 | 0.6225 |
| Tb927.10.90 | 4.9239 | 16.8138 | 13.5446 | 21.0760 | 8.3475 | 24.5755 | -0.6116 | 0.2085 |
| Tb927.10.900 | 51.7008 | 45.6375 | 62.3050 | 9.1462 | 14.0238 | 25.4378 | 1.7176 | 2.0821 |
| Tb927.10.9010 | 22.1575 | 7.2059 | 2.7089 | 26.6433 | 34.7256 | 37.5100 | -1.6104 | 1.0465 |
| Tb927.10.9025 | 24.6194 | 16.8138 | 27.0891 | 11.5322 | 19.0323 | 10.3476 | 0.7361 | 0.3713 |

| | | | | | | | | |
|---|---|---|---|---|---|---|---|---|
| Tb927.10.9030 | 76.3202 | 84.0690 | 83.9763 | 30.6199 | 11.6865 | 20.2640 | 1.9697 | 3.7288 |
| Tb927.10.9050 | 209.2651 | 353.0899 | 208.5863 | 210.7601 | 305.8522 | 272.9179 | -0.0322 | 0.0241 |
| Tb927.10.9060 | 1836.6088 | 1895.1558 | 2205.0556 | 1892.8646 | 1986.3699 | 2224.7332 | -0.0408 | 0.0956 |
| Tb927.10.9090 | 423.4540 | 429.9530 | 346.7409 | 292.6782 | 344.2507 | 309.1344 | 0.3446 | 0.9743 |
| Tb927.10.910 | 578.5564 | 655.7383 | 511.9846 | 435.4384 | 521.5515 | 517.8110 | 0.2453 | 0.6616 |
| Tb927.10.9110 | 354.5197 | 425.1490 | 270.8913 | 397.2630 | 310.1929 | 483.3190 | -0.1775 | 0.2377 |
| Tb927.10.9120 | 209.2651 | 194.5597 | 257.3468 | 217.5204 | 199.0043 | 211.2634 | 0.0720 | 0.0819 |
| Tb927.10.9130 | 302.8189 | 213.7755 | 260.0557 | 258.0817 | 215.3654 | 218.1618 | 0.1669 | 0.2387 |
| Tb927.10.9150 | 199.4173 | 168.1380 | 227.5487 | 151.1110 | 242.4113 | 235.4078 | -0.0822 | 0.0716 |
| Tb927.10.9170 | 66.4724 | 120.0986 | 51.4694 | 80.7251 | 97.4987 | 53.0314 | 0.0454 | 0.0207 |
| Tb927.10.9180 | 27.0814 | 7.2059 | 8.1267 | 133.6140 | 143.5769 | 133.2253 | -3.2654 | 9.2516 |
| Tb927.10.920 | 59.0866 | 64.8532 | 105.6476 | 47.3216 | 57.7647 | 50.8757 | 0.5514 | 0.5616 |
| Tb927.10.9200 | 54.1627 | 43.2355 | 21.6713 | 331.6490 | 321.8794 | 309.1344 | -3.0011 | 20.9082 |
| Tb927.10.9220 | 2.4619 | 4.8039 | 2.7089 | 25.4503 | 11.0187 | 16.3837 | -2.3958 | 1.0970 |
| Tb927.10.9250 | 96.0157 | 79.2651 | 81.2674 | 84.3041 | 102.5072 | 126.3269 | -0.2864 | 0.2782 |
| Tb927.10.9260 | 132.9449 | 112.8927 | 62.3050 | 90.2690 | 44.4087 | 66.3971 | 0.6212 | 0.6135 |
| Tb927.10.9280 | 73.8583 | 98.4808 | 70.4318 | 54.8772 | 66.1122 | 75.0201 | 0.3118 | 0.2799 |
| Tb927.10.9290 | 157.5643 | 156.1282 | 81.2674 | 142.3625 | 162.6092 | 128.0515 | -0.1281 | 0.1045 |
| Tb927.10.930 | 56.6247 | 98.4808 | 62.3050 | 38.9707 | 32.0544 | 32.7674 | 1.0700 | 1.5168 |
| Tb927.10.9300 | 64.0105 | 45.6375 | 48.7604 | 11.5322 | 11.0187 | 4.3115 | 2.5529 | 4.1525 |
| Tb927.10.9320 | 169.8740 | 206.5696 | 146.2813 | 130.8303 | 86.4800 | 123.7400 | 0.6200 | 1.1259 |
| Tb927.10.9330 | 1194.0419 | 1090.4952 | 772.0403 | 614.3857 | 735.2474 | 593.2622 | 0.6547 | 3.2717 |
| Tb927.10.9350 | 763.2021 | 562.0614 | 831.6364 | 506.2220 | 481.8174 | 449.2581 | 0.5837 | 2.7784 |
| Tb927.10.9380 | 221.5748 | 309.8544 | 222.1309 | 319.7191 | 310.5268 | 352.6806 | -0.3804 | 0.8842 |
| Tb927.10.9390 | 51.7008 | 98.4808 | 97.5209 | 64.4210 | 97.8326 | 111.6678 | -0.1466 | 0.0919 |
| Tb927.10.9410 | 187.1076 | 360.2958 | 373.8301 | 240.9823 | 261.7774 | 264.7260 | 0.2620 | 0.3532 |
| Tb927.10.9420 | 103.4016 | 201.7656 | 116.4833 | 160.2572 | 110.1869 | 130.6384 | 0.0757 | 0.0519 |
| Tb927.10.9430 | 164.9501 | 88.8730 | 148.9902 | 99.4152 | 55.4274 | 69.4151 | 0.8443 | 1.2588 |
| Tb927.10.9445 | 123.0971 | 136.9124 | 184.2061 | 226.2689 | 159.9380 | 236.2701 | -0.4893 | 0.8071 |
| Tb927.10.9450 | 22.1575 | 14.4118 | 21.6713 | 45.7310 | 41.4036 | 43.1150 | -1.1651 | 1.0738 |
| Tb927.10.9465 | 29.5433 | 28.8237 | 75.8496 | 47.3216 | 42.7392 | 52.1691 | -0.0937 | 0.0390 |
| Tb927.10.9466 | 81.2441 | 108.0887 | 119.1922 | 159.8596 | 92.1563 | 101.3202 | -0.1970 | 0.1565 |
| Tb927.10.9560 | 883.8372 | 1263.4372 | 1045.6406 | 789.3563 | 711.8744 | 744.1646 | 0.5085 | 2.8162 |
| Tb927.10.9610 | 482.5407 | 290.6386 | 314.2340 | 202.8069 | 174.6296 | 169.8730 | 0.9912 | 3.9437 |
| Tb927.10.9620 | 46.7769 | 151.3242 | 116.4833 | 71.5789 | 57.7647 | 37.0789 | 0.9177 | 0.9688 |
| Tb927.10.9650 | 81.2441 | 96.0789 | 54.1783 | 92.2573 | 107.5157 | 56.9118 | -0.1461 | 0.0895 |
| Tb927.10.9660 | 280.6614 | 338.6780 | 430.7172 | 359.8829 | 318.2065 | 300.9426 | 0.0983 | 0.1279 |
| Tb927.10.9720 | 526.8556 | 590.8851 | 468.6420 | 288.7016 | 297.1708 | 331.9854 | 0.7915 | 5.2889 |
| Tb927.10.9760 | 128.0210 | 132.1085 | 100.2298 | 177.7543 | 114.1937 | 153.9205 | -0.3034 | 0.3487 |
| Tb927.10.9770 | 118.1732 | 110.4907 | 65.0139 | 119.2982 | 129.8870 | 93.5595 | -0.2187 | 0.1907 |
| Tb927.10.9790 | 39.3911 | 52.8434 | 70.4318 | 53.6842 | 64.4427 | 50.8757 | -0.0612 | 0.0292 |
| Tb927.10.980 | 24.6194 | 19.2158 | 10.8357 | 30.2222 | 19.3662 | 17.2460 | -0.2826 | 0.1030 |
| Tb927.10.9810 | 992.1627 | 946.3769 | 912.9038 | 820.3739 | 728.5694 | 682.5102 | 0.3540 | 1.8718 |
| Tb927.10.9820 | 216.6509 | 158.5301 | 151.6992 | 179.7426 | 123.5429 | 192.2928 | 0.0910 | 0.0767 |
| Tb927.10.9830 | 49.2388 | 96.0789 | 105.6476 | 73.9649 | 93.1580 | 99.5956 | -0.0908 | 0.0548 |
| Tb927.10.9860 | 71.3963 | 62.4513 | 75.8496 | 19.0877 | 20.0340 | 0.8623 | 2.3846 | 2.1313 |
| Tb927.10.9870 | 130.4829 | 110.4907 | 214.0042 | 243.3683 | 221.7095 | 209.1077 | -0.5739 | 1.0537 |
| Tb927.10.9890 | 59.0866 | 74.4611 | 43.3426 | 19.4854 | 30.3849 | 18.5394 | 1.3704 | 1.7996 |
| Tb927.10.9900 | 1309.7532 | 1323.4865 | 1500.7381 | 2371.2503 | 2287.2136 | 2240.2546 | -0.7401 | 14.8424 |
| Tb927.10.9910 | 561.3228 | 506.8161 | 444.2618 | 403.2279 | 420.7137 | 398.3825 | 0.3086 | 1.0198 |
| Tb927.10.9930 | 19.6955 | 24.0197 | 48.7604 | 45.7310 | 64.7766 | 51.3068 | -0.8195 | 0.6740 |
| Tb927.10.9950 | 113.2493 | 148.9223 | 279.0181 | 99.0175 | 94.4936 | 106.4940 | 0.8468 | 1.4349 |
| Tb927.10.9960 | 317.5905 | 425.1490 | 387.3746 | 310.5730 | 300.8437 | 375.1004 | 0.1968 | 0.3603 |
| Tb927.10.9990 | 81.2441 | 91.2749 | 40.6337 | 40.5614 | 31.7205 | 41.8215 | 0.9089 | 1.0450 |
| Tb927.11.100 | 7.3858 | 33.6276 | 2.7089 | 0.7953 | 0.3339 | 3.0180 | 3.4319 | 1.5309 |
| Tb927.11.10000 | 98.4777 | 76.8631 | 116.4833 | 135.2046 | 159.2702 | 155.6451 | -0.6299 | 1.1466 |
| Tb927.11.10020 | 647.4908 | 754.2192 | 742.2423 | 767.0874 | 754.9474 | 890.7556 | -0.1703 | 0.4821 |
| Tb927.11.10040 | 1565.7952 | 1381.1338 | 1619.9303 | 1268.9351 | 1251.7903 | 1289.5692 | 0.2604 | 1.6320 |
| Tb927.11.10060 | 285.5853 | 235.3932 | 138.1546 | 290.2923 | 245.4164 | 219.8864 | -0.1933 | 0.2123 |
| Tb927.11.10080 | 46.7769 | 96.0789 | 46.0515 | 69.1929 | 104.5106 | 105.2006 | -0.5567 | 0.5170 |
| Tb927.11.1010 | 51.7008 | 57.6473 | 35.2159 | 88.2807 | 66.4461 | 114.2547 | -0.8887 | 1.1009 |
| Tb927.11.10110 | 125.5590 | 43.2355 | 67.7228 | 79.9298 | 81.8055 | 58.6364 | 0.1015 | 0.0521 |
| Tb927.11.10120 | 184.6457 | 139.3144 | 78.5585 | 249.7309 | 227.0519 | 240.5816 | -0.8278 | 1.8457 |
| Tb927.11.10130 | 285.5853 | 333.8741 | 232.9666 | 389.7074 | 389.9950 | 449.2581 | -0.5241 | 1.7286 |
| Tb927.11.10140 | 27.0814 | 28.8237 | 40.6337 | 112.5380 | 91.4885 | 97.8710 | -1.6516 | 3.5575 |
| Tb927.11.10150 | 1218.6613 | 1212.9958 | 1544.0807 | 955.5785 | 961.6314 | 1039.9334 | 0.4256 | 2.6950 |
| Tb927.11.10170 | 12.3097 | 40.8335 | 73.1407 | 66.4093 | 64.4427 | 19.8329 | -0.2627 | 0.0970 |
| Tb927.11.10180 | 322.5144 | 271.4228 | 571.5807 | 290.6899 | 276.1351 | 308.2721 | 0.4101 | 0.6822 |
| Tb927.11.1020 | 280.6614 | 223.3834 | 238.3844 | 268.0233 | 290.4928 | 279.8163 | -0.1753 | 0.2987 |
| Tb927.11.10210 | 135.4068 | 139.3144 | 65.0139 | 134.4093 | 98.5004 | 118.5662 | -0.0427 | 0.0243 |

| | | | | | | | | |
|---|---|---|---|---|---|---|---|---|
| Tb927.11.10220 | 162.4882 | 74.4611 | 81.2674 | 56.4678 | 53.0901 | 49.1511 | 1.0050 | 1.5211 |
| Tb927.11.10230 | 280.6614 | 230.5893 | 230.2576 | 263.2513 | 231.3926 | 230.6652 | 0.0328 | 0.0332 |
| Tb927.11.10250 | 39.3911 | 40.8335 | 21.6713 | 68.7953 | 98.8343 | 52.1691 | -1.1034 | 1.2270 |
| Tb927.11.10270 | 824.7506 | 698.9738 | 709.7353 | 589.3331 | 565.2924 | 566.9621 | 0.3760 | 1.9661 |
| Tb927.11.10280 | 7824.0520 | 7683.9081 | 7999.4215 | 7156.6983 | 7508.7387 | 6937.6323 | 0.1216 | 0.9959 |
| Tb927.11.10300 | 206.8031 | 146.5203 | 151.6992 | 228.6549 | 260.1079 | 287.1458 | -0.6183 | 1.5785 |
| Tb927.11.10320 | 448.0735 | 309.8544 | 560.7451 | 293.8712 | 307.5217 | 203.5027 | 0.7092 | 1.8501 |
| Tb927.11.10330 | 108.3255 | 40.8335 | 43.3426 | 99.8128 | 65.4444 | 97.0087 | -0.4425 | 0.3298 |
| Tb927.11.10340 | 86.1680 | 129.7065 | 94.8120 | 32.2105 | 30.0510 | 20.6952 | 1.9041 | 5.2703 |
| Tb927.11.10370 | 39.3911 | 48.0394 | 29.7980 | 49.3099 | 51.4206 | 31.9051 | -0.1750 | 0.0877 |
| Tb927.11.10390 | 152.6404 | 206.5696 | 238.3844 | 176.9590 | 212.6942 | 152.1959 | 0.1379 | 0.1425 |
| Tb927.11.10400 | 73.8583 | 16.8138 | 13.5446 | 52.4912 | 57.7647 | 65.5348 | -0.7484 | 0.4506 |
| Tb927.11.10410 | 366.8294 | 245.0011 | 289.8537 | 196.4444 | 222.0434 | 217.7307 | 0.5028 | 1.3203 |
| Tb927.11.10420 | 83.7060 | 45.6375 | 37.9248 | 46.9240 | 27.3798 | 52.1691 | 0.4089 | 0.2566 |
| Tb927.11.10440 | 36.9291 | 194.5597 | 78.5585 | 206.7835 | 208.0196 | 224.6291 | -1.0405 | 1.3155 |
| Tb927.11.10450 | 401.2966 | 391.5214 | 371.1211 | 238.1987 | 266.1181 | 234.5455 | 0.6555 | 3.2909 |
| Tb927.11.10460 | 278.1995 | 216.1775 | 249.2200 | 359.4852 | 377.6407 | 324.6558 | -0.5150 | 1.6726 |
| Tb927.11.10470 | 497.3123 | 778.2389 | 910.1949 | 606.0348 | 557.2788 | 641.1198 | 0.2754 | 0.5538 |
| Tb927.11.10480 | 1272.8241 | 1044.8578 | 1265.0626 | 1115.0404 | 1044.4386 | 996.3873 | 0.1820 | 0.6616 |
| Tb927.11.10500 | 120.6352 | 117.6966 | 78.5585 | 79.9298 | 70.1190 | 124.1712 | 0.2138 | 0.1648 |
| Tb927.11.10520 | 44.3150 | 52.8434 | 29.7980 | 1.9883 | 2.0034 | 1.2934 | 4.5789 | 8.7278 |
| Tb927.11.10530 | 91.0919 | 91.2749 | 81.2674 | 81.1228 | 77.4648 | 80.6250 | 0.1420 | 0.1154 |
| Tb927.11.10540 | 253.5800 | 218.5794 | 295.2716 | 209.9648 | 264.7825 | 211.2634 | 0.1584 | 0.2172 |
| Tb927.11.10560 | 189.5695 | 254.6090 | 162.5348 | 128.0467 | 100.8377 | 140.5549 | 0.7199 | 1.5962 |
| Tb927.11.10580 | 76.3202 | 98.4808 | 56.8872 | 24.2573 | 17.0289 | 28.0247 | 1.7487 | 3.3979 |
| Tb927.11.10590 | 472.6929 | 192.1578 | 83.9763 | 223.0876 | 240.7418 | 196.1732 | 0.1830 | 0.0598 |
| Tb927.11.1060 | 12.3097 | 12.0099 | 67.7228 | 34.5965 | 38.7324 | 13.7968 | 0.0653 | 0.0159 |
| Tb927.11.10600 | 268.3517 | 232.9913 | 189.6239 | 200.8186 | 173.2940 | 175.0468 | 0.3340 | 0.6127 |
| Tb927.11.10610 | 147.7165 | 271.4228 | 241.0933 | 176.1637 | 138.2345 | 140.1237 | 0.5385 | 0.9566 |
| Tb927.11.10630 | 260.9659 | 216.1775 | 224.8398 | 101.0058 | 155.5973 | 125.0335 | 0.8780 | 2.6306 |
| Tb927.11.10690 | 214.1890 | 136.9124 | 111.0655 | 160.2572 | 168.2855 | 142.2795 | -0.0242 | 0.0159 |
| Tb927.11.1070 | 1203.8897 | 1109.7110 | 1386.9637 | 1440.3268 | 1432.7640 | 1591.8053 | -0.2722 | 1.3689 |
| Tb927.11.10700 | 280.6614 | 319.4623 | 365.7033 | 325.2864 | 370.9627 | 302.6672 | -0.0512 | 0.0627 |
| Tb927.11.10720 | 56.6247 | 76.8631 | 111.0655 | 87.8830 | 69.7851 | 67.6905 | 0.1128 | 0.0707 |
| Tb927.11.10740 | 300.3569 | 177.7459 | 184.2061 | 241.3800 | 268.4554 | 247.9112 | -0.1931 | 0.2437 |
| Tb927.11.10770 | 49.2388 | 33.6276 | 10.8357 | 31.0175 | 27.0459 | 39.6658 | -0.0505 | 0.0159 |
| Tb927.11.10780 | 224.0367 | 182.5499 | 257.3468 | 424.7016 | 321.8794 | 320.7755 | -0.6877 | 2.1711 |
| Tb927.11.1080 | 125.5590 | 79.2651 | 102.9387 | 81.5204 | 129.5531 | 81.4873 | 0.0705 | 0.0428 |
| Tb927.11.10800 | 256.0420 | 264.2169 | 316.9429 | 339.6022 | 254.7655 | 325.0870 | -0.1363 | 0.1929 |
| Tb927.11.10810 | 147.7165 | 160.9321 | 238.3844 | 280.3507 | 218.7044 | 219.4553 | -0.3977 | 0.6591 |
| Tb927.11.10820 | 59.0866 | 31.2256 | 29.7980 | 10.7368 | 27.7137 | 19.4017 | 1.0530 | 0.7627 |
| Tb927.11.10840 | 677.0341 | 771.0330 | 880.3969 | 799.6955 | 793.6798 | 701.4808 | 0.0192 | 0.0277 |
| Tb927.11.10850 | 440.6876 | 461.1786 | 446.9707 | 386.1285 | 397.3408 | 404.8497 | 0.1830 | 0.4750 |
| Tb927.11.10860 | 130.4829 | 235.3932 | 121.9011 | 152.7017 | 248.7553 | 204.7962 | -0.3107 | 0.3305 |
| Tb927.11.10870 | 64.0105 | 91.2749 | 67.7228 | 135.2046 | 174.9635 | 181.0829 | -1.1366 | 2.9240 |
| Tb927.11.10880 | 829.6745 | 470.7865 | 587.8342 | 309.3800 | 375.6373 | 432.0122 | 0.7576 | 2.6668 |
| Tb927.11.10890 | 49.2388 | 7.2059 | 40.6337 | 42.1520 | 26.7120 | 40.0969 | -0.1707 | 0.0604 |
| Tb927.11.10930 | 248.6562 | 172.9420 | 276.3092 | 163.0409 | 175.9652 | 219.8864 | 0.3184 | 0.4764 |
| Tb927.11.10960 | 39.3911 | 12.0099 | 8.1267 | 36.9824 | 19.0323 | 31.0428 | -0.5400 | 0.2230 |
| Tb927.11.10970 | 253.5800 | 158.5301 | 189.6239 | 163.8362 | 163.6109 | 169.4419 | 0.2764 | 0.4067 |
| Tb927.11.11030 | 288.0472 | 314.6583 | 232.9666 | 260.0701 | 159.6041 | 194.0174 | 0.4480 | 0.8254 |
| Tb927.11.11040 | 98.4777 | 165.7361 | 143.5724 | 313.3566 | 220.0400 | 286.7147 | -1.0074 | 3.0774 |
| Tb927.11.11080 | 450.5354 | 449.1687 | 452.3885 | 429.0758 | 459.7800 | 452.2762 | 0.0115 | 0.0155 |
| Tb927.11.11090 | 91.0919 | 108.0887 | 59.5961 | 191.6724 | 202.3433 | 199.6224 | -1.1906 | 3.7990 |
| Tb927.11.11100 | 263.4278 | 201.7656 | 276.3092 | 128.0467 | 161.6075 | 203.5027 | 0.5874 | 1.2300 |
| Tb927.11.11110 | 489.9265 | 362.6978 | 582.4164 | 280.3507 | 328.5574 | 351.3871 | 0.5773 | 1.8536 |
| Tb927.11.11130 | 2.4619 | 2.4020 | 2.7089 | 3.9766 | 4.6746 | 6.4672 | -0.9981 | 0.1942 |
| Tb927.11.11150 | 164.9501 | 129.7065 | 54.1783 | 163.0409 | 145.5803 | 131.5007 | -0.3296 | 0.2959 |
| Tb927.11.11160 | 4.9239 | 9.6079 | 2.7089 | 147.5321 | 116.1971 | 112.0990 | -4.4195 | 9.6358 |
| Tb927.11.11210 | 142.7926 | 170.5400 | 78.5585 | 235.8128 | 164.6126 | 187.9813 | -0.5802 | 0.8752 |
| Tb927.11.11220 | 150.1785 | 156.1282 | 176.0794 | 38.9707 | 24.7086 | 22.4198 | 2.4856 | 11.8644 |
| Tb927.11.11250 | 546.5511 | 329.0701 | 338.6142 | 437.8244 | 532.2363 | 529.8832 | -0.3039 | 0.5738 |
| Tb927.11.11260 | 93.5538 | 266.6189 | 181.4972 | 170.1987 | 119.5361 | 127.1892 | 0.3787 | 0.3705 |
| Tb927.11.11270 | 12.3097 | 2.4020 | 2.7089 | 30.6199 | 27.0459 | 3.4492 | -1.8054 | 0.6679 |
| Tb927.11.11290 | 103.4016 | 105.6868 | 192.3329 | 135.9999 | 138.2345 | 128.0515 | -0.0095 | 0.0063 |
| Tb927.11.1130 | 61.5486 | 74.4611 | 51.4694 | 1.1930 | 2.3373 | 3.0180 | 4.8463 | 13.1367 |
| Tb927.11.11320 | 445.6115 | 422.7471 | 476.7688 | 398.4559 | 471.4665 | 358.7167 | 0.1288 | 0.2284 |
| Tb927.11.11330 | 160.0262 | 115.2947 | 159.8259 | 128.8420 | 131.8904 | 131.0696 | 0.1489 | 0.1579 |
| Tb927.11.11350 | 4.9239 | 7.2059 | 27.0891 | 38.9707 | 35.3934 | 34.9231 | -1.5030 | 1.0472 |
| Tb927.11.11360 | 115.7113 | 144.1183 | 132.7368 | 429.0758 | 454.4376 | 452.7073 | -1.7669 | 17.3373 |

| | | | | | | | | |
|---|---|---|---|---|---|---|---|---|
| Tb927.11.11370 | 100.9396 | 105.6868 | 121.9011 | 422.7132 | 428.0595 | 456.5877 | -1.9956 | 20.1117 |
| Tb927.11.11430 | 256.0420 | 297.8445 | 341.3231 | 206.7835 | 220.0400 | 177.2026 | 0.5649 | 1.6808 |
| Tb927.11.11435 | 103.4016 | 103.2848 | 130.0278 | 196.4444 | 177.9686 | 164.2681 | -0.6814 | 1.5600 |
| Tb927.11.11450 | 93.5538 | 189.7558 | 132.7368 | 40.9590 | 75.1275 | 39.6658 | 1.4152 | 2.7365 |
| Tb927.11.11460 | 118.1732 | 196.9617 | 148.9902 | 83.9064 | 94.1597 | 128.0515 | 0.6026 | 0.9275 |
| Tb927.11.11470 | 233.8845 | 208.9716 | 249.2200 | 192.8654 | 150.2549 | 157.3697 | 0.4666 | 1.0467 |
| Tb927.11.11490 | 401.2966 | 518.8259 | 379.2479 | 289.4969 | 315.8692 | 334.1411 | 0.4699 | 1.5655 |
| Tb927.11.1150 | 440.6876 | 381.9135 | 482.1866 | 354.7133 | 494.1717 | 453.5696 | 0.0007 | 0.0009 |
| Tb927.11.11500 | 359.4435 | 374.7076 | 300.6894 | 317.7308 | 245.0825 | 282.8343 | 0.2938 | 0.6340 |
| Tb927.11.11510 | 27.0814 | 50.4414 | 21.6713 | 51.2982 | 58.0986 | 80.1939 | -0.9253 | 0.8767 |
| Tb927.11.11530 | 105.8635 | 81.6670 | 67.7228 | 119.6958 | 112.8581 | 118.5662 | -0.4564 | 0.6019 |
| Tb927.11.11550 | 194.4934 | 271.4228 | 208.5863 | 243.7660 | 231.7265 | 192.7240 | 0.0147 | 0.0133 |
| Tb927.11.11560 | 206.8031 | 223.3834 | 219.4220 | 249.7309 | 230.0570 | 195.7420 | -0.0570 | 0.0610 |
| Tb927.11.11570 | 2.4619 | 4.8039 | 10.8357 | 7.5556 | 8.6814 | 20.6952 | -1.0429 | 0.3201 |
| Tb927.11.11590 | 814.9028 | 785.4448 | 823.5097 | 744.8184 | 669.1352 | 896.3605 | 0.0697 | 0.1261 |
| Tb927.11.11600 | 29.5433 | 31.2256 | 46.0515 | 2.3860 | 0.6678 | 12.9345 | 2.7542 | 1.9014 |
| Tb927.11.11610 | 125.5590 | 88.8730 | 113.7744 | 105.3801 | 158.9363 | 127.1892 | -0.2567 | 0.2612 |
| Tb927.11.11620 | 130.4829 | 110.4907 | 157.1170 | 178.1520 | 161.6075 | 201.3470 | -0.4458 | 0.7672 |
| Tb927.11.11640 | 132.9449 | 141.7163 | 167.9526 | 143.1578 | 204.3467 | 169.4419 | -0.2271 | 0.2735 |
| Tb927.11.11650 | 435.7638 | 329.0701 | 465.9331 | 299.8361 | 254.4316 | 203.0716 | 0.6985 | 2.3074 |
| Tb927.11.11660 | 1462.3936 | 1181.7702 | 1132.3258 | 1282.8532 | 1332.2602 | 1476.2571 | -0.1146 | 0.3080 |
| Tb927.11.11680 | 34.4672 | 36.0296 | 56.8872 | 68.3976 | 94.8275 | 106.0629 | -1.0870 | 1.5381 |
| Tb927.11.11690 | 1004.4724 | 992.0144 | 937.2841 | 790.5493 | 968.9772 | 748.0450 | 0.2262 | 0.7384 |
| Tb927.11.11700 | 292.9711 | 276.2268 | 186.9150 | 170.5964 | 207.3518 | 227.6471 | 0.3235 | 0.5179 |
| Tb927.11.11720 | 1794.7558 | 1594.9093 | 1760.7938 | 1740.9582 | 1764.9943 | 1847.0460 | -0.0560 | 0.1800 |
| Tb927.11.11730 | 105.8635 | 129.7065 | 97.5209 | 99.0175 | 108.8513 | 77.6070 | 0.2235 | 0.2153 |
| Tb927.11.11770 | 196.9554 | 252.2070 | 230.2576 | 156.6783 | 139.2362 | 140.1237 | 0.6402 | 1.8772 |
| Tb927.11.11790 | 438.2257 | 237.7952 | 346.7409 | 233.0291 | 270.1249 | 327.6739 | 0.2995 | 0.4504 |
| Tb927.11.1180 | 68.9344 | 33.6276 | 46.0515 | 52.8889 | 45.4104 | 48.2888 | 0.0200 | 0.0091 |
| Tb927.11.11810 | 930.6141 | 999.2203 | 983.3356 | 667.2745 | 592.6721 | 660.5216 | 0.6016 | 5.8445 |
| Tb927.11.11860 | 24.6194 | 21.6177 | 18.9624 | 211.1578 | 210.0230 | 217.2995 | -3.2874 | 16.4479 |
| Tb927.11.11900 | 2193.5904 | 2608.5415 | 2503.0360 | 2228.4902 | 2414.0955 | 2307.5140 | 0.0717 | 0.2434 |
| Tb927.11.11910 | 132.9449 | 76.8631 | 81.2674 | 104.1871 | 149.2532 | 102.1825 | -0.2888 | 0.2629 |
| Tb927.11.11930 | 19.6955 | 21.6177 | 13.5446 | 1.9883 | 3.3390 | 6.4672 | 2.2284 | 1.4193 |
| Tb927.11.11950 | 100.9396 | 84.0690 | 157.1170 | 47.3216 | 63.7749 | 113.8236 | 0.6031 | 0.5679 |
| Tb927.11.1200 | 46.7769 | 67.2552 | 35.2159 | 66.4093 | 49.0833 | 74.5889 | -0.3414 | 0.2408 |
| Tb927.11.12040 | 2.4619 | 45.6375 | 21.6713 | 60.0468 | 48.0816 | 47.4265 | -1.1524 | 0.7403 |
| Tb927.11.12045 | 76.3202 | 12.0099 | 37.9248 | 101.4035 | 90.8207 | 113.3924 | -1.2761 | 1.4257 |
| Tb927.11.12060 | 130.4829 | 177.7459 | 159.8259 | 272.7952 | 239.0723 | 213.4192 | -0.6319 | 1.6103 |
| Tb927.11.12070 | 110.7874 | 232.9913 | 205.8774 | 352.3273 | 456.4410 | 404.4186 | -1.1432 | 4.2578 |
| Tb927.11.1210 | 34.4672 | 19.2158 | 13.5446 | 24.2573 | 27.7137 | 61.6544 | -0.7497 | 0.4048 |
| Tb927.11.12160 | 312.6666 | 293.0406 | 381.9568 | 40.5614 | 38.0646 | 44.8396 | 3.0005 | 37.5546 |
| Tb927.11.12190 | 9.8478 | 96.0789 | 105.6476 | 89.0760 | 119.8700 | 115.9793 | -0.6221 | 0.3889 |
| Tb927.11.1220 | 4911.5745 | 4948.0621 | 5406.9913 | 4020.3490 | 3813.8035 | 3970.8901 | 0.3706 | 6.3360 |
| Tb927.11.12210 | 128.0210 | 134.5104 | 192.3329 | 432.6548 | 418.0425 | 356.5609 | -1.4141 | 8.8894 |
| Tb927.11.12230 | 19.6955 | 12.0099 | 35.2159 | 5.5672 | 3.6729 | 9.0541 | 1.8711 | 1.2223 |
| Tb927.11.12250 | 147.7165 | 55.2454 | 157.1170 | 65.6140 | 56.0952 | 39.2346 | 1.1575 | 1.6317 |
| Tb927.11.12340 | 59.0866 | 79.2651 | 102.9387 | 161.8479 | 192.6602 | 153.9205 | -1.0813 | 2.7331 |
| Tb927.11.12360 | 34.4672 | 26.4217 | 27.0891 | 36.9824 | 13.6899 | 34.4920 | 0.0507 | 0.0156 |
| Tb927.11.12370 | 268.3517 | 172.9420 | 238.3844 | 262.4560 | 215.3654 | 247.4800 | -0.0947 | 0.1036 |
| Tb927.11.12380 | 681.9580 | 456.3747 | 460.5153 | 487.1343 | 474.8055 | 556.1833 | 0.0760 | 0.1035 |
| Tb927.11.12390 | 352.0577 | 74.4611 | 157.1170 | 100.6081 | 100.5038 | 111.6678 | 0.9003 | 1.0230 |
| Tb927.11.12400 | 145.2546 | 86.4710 | 105.6476 | 43.3450 | 58.4325 | 46.1330 | 1.1878 | 2.5099 |
| Tb927.11.12425 | 54.1627 | 64.8532 | 35.2159 | 72.7719 | 45.7443 | 75.4512 | -0.3233 | 0.2208 |
| Tb927.11.12430 | 115.7113 | 213.7755 | 148.9902 | 121.2865 | 140.9057 | 93.5595 | 0.4278 | 0.5326 |
| Tb927.11.12440 | 551.4750 | 583.6792 | 558.0362 | 656.5377 | 661.4555 | 706.2235 | -0.2571 | 1.0086 |
| Tb927.11.12480 | 745.9685 | 446.7668 | 501.1490 | 467.2512 | 633.0740 | 673.4561 | -0.0661 | 0.0721 |
| Tb927.11.12510 | 88.6299 | 127.3045 | 37.9248 | 82.7134 | 115.8632 | 115.1170 | -0.2982 | 0.2127 |
| Tb927.11.12570 | 204.3412 | 273.8248 | 138.1546 | 184.5145 | 245.7503 | 169.0107 | 0.0434 | 0.0299 |
| Tb927.11.12580 | 66.4724 | 151.3242 | 94.8120 | 120.8888 | 116.5310 | 119.4285 | -0.1882 | 0.1517 |
| Tb927.11.12590 | 337.2861 | 312.2563 | 195.0418 | 312.5613 | 230.7248 | 214.7126 | 0.1590 | 0.1762 |
| Tb927.11.12600 | 54.1627 | 86.4710 | 86.6852 | 210.7601 | 202.6772 | 212.5569 | -1.4637 | 5.8085 |
| Tb927.11.12620 | 135.4068 | 124.9025 | 135.4457 | 74.7602 | 102.8411 | 63.8102 | 0.7101 | 1.2126 |
| Tb927.11.12640 | 514.5459 | 490.0023 | 555.3273 | 575.0173 | 442.4172 | 501.4273 | 0.0380 | 0.0531 |
| Tb927.11.12650 | 41.8530 | 21.6177 | 40.6337 | 46.1286 | 67.7817 | 40.0969 | -0.5713 | 0.4036 |
| Tb927.11.12660 | 283.1233 | 439.5609 | 395.5014 | 359.4852 | 349.9270 | 361.7347 | 0.0619 | 0.0769 |
| Tb927.11.1270 | 36.9291 | 16.8138 | 18.9624 | 9.9415 | 20.7018 | 42.2527 | 0.0000 | 0.0000 |
| Tb927.11.12760 | 155.1024 | 112.8927 | 159.8259 | 95.8362 | 110.5208 | 142.2795 | 0.2940 | 0.3369 |
| Tb927.11.12780 | 7.3858 | 9.6079 | 13.5446 | 35.7895 | 26.3781 | 29.3182 | -1.5910 | 1.1680 |
| Tb927.11.12800 | 4.9239 | 4.8039 | 8.1267 | 34.1988 | 28.7154 | 35.7854 | -2.4786 | 2.0590 |

| | | | | | | | | |
|---|---|---|---|---|---|---|---|---|
| Tb927.11.12820 | 4.9239 | 12.0099 | 8.1267 | 36.5848 | 34.0578 | 37.5100 | -2.1054 | 1.8719 |
| Tb927.11.12830 | 29.5433 | 19.2158 | 124.6100 | 54.0818 | 46.4121 | 60.3610 | 0.0985 | 0.0320 |
| Tb927.11.1290 | 76.3202 | 88.8730 | 119.1922 | 75.5555 | 89.8190 | 119.8597 | -0.0071 | 0.0044 |
| Tb927.11.12910 | 312.6666 | 264.2169 | 365.7033 | 120.8888 | 149.2532 | 159.5254 | 1.1314 | 5.6195 |
| Tb927.11.12940 | 162.4882 | 117.6966 | 67.7228 | 87.8830 | 74.7936 | 126.7581 | 0.2709 | 0.2096 |
| Tb927.11.12960 | 128.0210 | 196.9617 | 151.6992 | 189.2865 | 161.6075 | 115.9793 | 0.0305 | 0.0206 |
| Tb927.11.12970 | 103.4016 | 48.0394 | 143.5724 | 95.8362 | 117.1988 | 70.7086 | 0.0494 | 0.0232 |
| Tb927.11.12980 | 17.2336 | 12.0099 | 21.6713 | 137.9882 | 140.2379 | 187.5502 | -3.2042 | 10.7903 |
| Tb927.11.13060 | 108.3255 | 81.6670 | 32.5070 | 61.6374 | 48.4155 | 40.5281 | 0.5687 | 0.4460 |
| Tb927.11.13070 | 110.7874 | 117.6966 | 154.4081 | 177.7543 | 161.6075 | 115.1170 | -0.2512 | 0.2681 |
| Tb927.11.13090 | 32.0052 | 50.4414 | 16.2535 | 36.5848 | 37.0629 | 28.8870 | -0.0464 | 0.0159 |
| Tb927.11.1310 | 315.1286 | 232.9913 | 170.6615 | 199.2280 | 239.4062 | 272.4867 | 0.0185 | 0.0143 |
| Tb927.11.13100 | 105.8635 | 55.2454 | 62.3050 | 110.5497 | 54.7596 | 77.6070 | -0.1185 | 0.0636 |
| Tb927.11.13120 | 654.8766 | 526.0318 | 536.3649 | 524.9120 | 583.9907 | 536.7816 | 0.0616 | 0.1064 |
| Tb927.11.13130 | 36.9291 | 88.8730 | 102.9387 | 393.6840 | 374.9695 | 328.5362 | -2.2684 | 12.7824 |
| Tb927.11.13150 | 270.8136 | 427.5510 | 292.5627 | 262.0584 | 241.4096 | 280.2474 | 0.3409 | 0.6692 |
| Tb927.11.13160 | 7.3858 | 7.2059 | 16.2535 | 29.8245 | 11.0187 | 10.7787 | -0.7538 | 0.2620 |
| Tb927.11.13190 | 27.0814 | 43.2355 | 16.2535 | 41.7544 | 36.3951 | 35.3543 | -0.3812 | 0.2056 |
| Tb927.11.1320 | 73.8583 | 60.0493 | 92.1031 | 73.5672 | 59.4342 | 50.0134 | 0.3001 | 0.2434 |
| Tb927.11.13210 | 790.2834 | 771.0330 | 896.6504 | 854.9704 | 937.2567 | 790.2977 | -0.0731 | 0.1587 |
| Tb927.11.13240 | 155.1024 | 153.7262 | 178.7883 | 140.3742 | 110.8547 | 120.2908 | 0.3913 | 0.6443 |
| Tb927.11.13250 | 285.5853 | 196.9617 | 268.1824 | 582.9705 | 549.9330 | 595.8491 | -1.2054 | 10.0870 |
| Tb927.11.13280 | 974.9291 | 1143.3386 | 1075.4386 | 133.2163 | 133.5599 | 245.3243 | 2.6431 | 31.1698 |
| Tb927.11.13290 | 41.8530 | 43.2355 | 16.2535 | 114.5263 | 56.7630 | 82.3496 | -1.3126 | 1.5741 |
| Tb927.11.1330 | 51.7008 | 33.6276 | 37.9248 | 68.3976 | 62.7732 | 63.3790 | -0.6578 | 0.6666 |
| Tb927.11.13300 | 68.9344 | 60.0493 | 73.1407 | 60.8421 | 34.3917 | 28.4559 | 0.7073 | 0.6519 |
| Tb927.11.13310 | 221.5748 | 177.7459 | 127.3189 | 137.5906 | 186.3161 | 114.6859 | 0.2652 | 0.2815 |
| Tb927.11.13320 | 531.7795 | 413.1392 | 501.1490 | 348.3507 | 375.9712 | 371.6512 | 0.3988 | 1.4474 |
| Tb927.11.13330 | 32.0052 | 9.6079 | 8.1267 | 18.6900 | 54.4257 | 25.8690 | -0.9889 | 0.4842 |
| Tb927.11.13340 | 14.7717 | 64.8532 | 37.9248 | 59.6491 | 72.4563 | 43.1150 | -0.5745 | 0.3630 |
| Tb927.11.13350 | 209.2651 | 355.4918 | 224.8398 | 200.4210 | 209.3552 | 199.1912 | 0.3770 | 0.6588 |
| Tb927.11.13370 | 86.1680 | 81.6670 | 73.1407 | 73.5672 | 62.7732 | 25.4378 | 0.5739 | 0.4580 |
| Tb927.11.1340 | 391.4488 | 502.0121 | 677.2284 | 475.2045 | 532.5702 | 492.3731 | 0.0636 | 0.0780 |
| Tb927.11.13410 | 709.0393 | 646.1304 | 701.6086 | 668.4675 | 668.1335 | 673.4561 | 0.0326 | 0.0627 |
| Tb927.11.13440 | 41.8530 | 2.4020 | 35.2159 | 12.7251 | 4.6746 | 28.0247 | 0.8071 | 0.2681 |
| Tb927.11.13450 | 1230.9710 | 980.0045 | 1278.6072 | 862.1282 | 845.1004 | 847.2095 | 0.4488 | 2.9249 |
| Tb927.11.13460 | 78.7821 | 38.4316 | 127.3189 | 85.0994 | 96.8309 | 63.3790 | -0.0127 | 0.0059 |
| Tb927.11.13470 | 93.5538 | 62.4513 | 48.7604 | 180.1403 | 169.6211 | 174.6157 | -1.3511 | 4.0649 |
| Tb927.11.13480 | 9.8478 | 24.0197 | 43.3426 | 44.5380 | 45.0765 | 38.8035 | -0.7461 | 0.4773 |
| Tb927.11.1350 | 49.2388 | 16.8138 | 46.0515 | 63.2280 | 69.1173 | 63.3790 | -0.8107 | 0.7553 |
| Tb927.11.13500 | 819.8267 | 744.6113 | 872.2701 | 774.6429 | 701.8574 | 718.2957 | 0.1498 | 0.4572 |
| Tb927.11.13510 | 61.5486 | 24.0197 | 35.2159 | 72.7719 | 62.4393 | 61.2233 | -0.7012 | 0.6286 |
| Tb927.11.13520 | 51.7008 | 40.8335 | 138.1546 | 69.5906 | 76.7970 | 125.4646 | -0.2443 | 0.1319 |
| Tb927.11.13530 | 46.7769 | 19.2158 | 2.7089 | 7.1579 | 11.3526 | 3.0180 | 1.6744 | 0.7530 |
| Tb927.11.13560 | 253.5800 | 288.2366 | 362.9944 | 247.7426 | 293.8318 | 225.9225 | 0.2340 | 0.3856 |
| Tb927.11.13580 | 66.4724 | 69.6572 | 29.7980 | 37.7778 | 44.4087 | 53.4626 | 0.2982 | 0.1865 |
| Tb927.11.13590 | 98.4777 | 81.6670 | 165.2437 | 51.2982 | 65.4444 | 73.2955 | 0.8569 | 1.2693 |
| Tb927.11.1360 | 41.8530 | 62.4513 | 51.4694 | 77.9415 | 87.1478 | 75.8824 | -0.6288 | 0.7337 |
| Tb927.11.13610 | 164.9501 | 163.3341 | 254.6379 | 155.0876 | 104.1767 | 165.5615 | 0.4545 | 0.6441 |
| Tb927.11.13640 | 472.6929 | 415.5411 | 371.1211 | 359.8829 | 456.7749 | 338.0215 | 0.1255 | 0.1944 |
| Tb927.11.13650 | 78.7821 | 43.2355 | 18.9624 | 39.7661 | 45.4104 | 47.8576 | 0.0906 | 0.0352 |
| Tb927.11.13660 | 194.4934 | 237.7952 | 235.6755 | 309.3800 | 366.6220 | 370.7889 | -0.6489 | 2.4095 |
| Tb927.11.13690 | 147.7165 | 69.6572 | 159.8259 | 74.7602 | 101.8394 | 90.1103 | 0.4956 | 0.5402 |
| Tb927.11.1370 | 34.4672 | 76.8631 | 51.4694 | 81.5204 | 81.4716 | 31.4739 | -0.2563 | 0.1298 |
| Tb927.11.13700 | 49.2388 | 7.2059 | 37.9248 | 38.5731 | 31.3866 | 30.6116 | -0.0966 | 0.0299 |
| Tb927.11.13750 | 398.8346 | 449.1687 | 319.6518 | 807.2511 | 794.3476 | 864.4555 | -1.0749 | 11.0338 |
| Tb927.11.13760 | 14.7717 | 52.8434 | 8.1267 | 30.6199 | 25.0425 | 37.9412 | -0.2928 | 0.1035 |
| Tb927.11.13785 | 88.6299 | 64.8532 | 65.0139 | 240.1870 | 195.9992 | 228.0783 | -1.6019 | 7.0030 |
| Tb927.11.13830 | 123.0971 | 144.1183 | 176.0794 | 90.6666 | 97.1648 | 80.1939 | 0.7222 | 1.5186 |
| Tb927.11.13840 | 1307.2913 | 1311.4766 | 1262.3537 | 1035.1106 | 946.6059 | 1246.8854 | 0.2664 | 1.0738 |
| Tb927.11.13850 | 98.4777 | 48.0394 | 181.4972 | 62.8304 | 62.4393 | 97.8710 | 0.5510 | 0.4435 |
| Tb927.11.13860 | 73.8583 | 108.0887 | 151.6992 | 77.5438 | 85.8122 | 87.0923 | 0.4091 | 0.4473 |
| Tb927.11.13870 | 113.2493 | 108.0887 | 124.6100 | 98.6198 | 97.8326 | 133.6565 | 0.0674 | 0.0503 |
| Tb927.11.1390 | 598.2519 | 427.5510 | 322.3607 | 435.8360 | 434.4036 | 459.1746 | 0.0226 | 0.0211 |
| Tb927.11.13950 | 78.7821 | 28.8237 | 51.4694 | 47.3216 | 60.1020 | 47.4265 | 0.0367 | 0.0151 |
| Tb927.11.13960 | 39.3911 | 43.2355 | 54.1783 | 64.4210 | 93.4919 | 52.6003 | -0.6272 | 0.5721 |
| Tb927.11.13990 | 125.5590 | 129.7065 | 170.6615 | 139.5789 | 117.5327 | 109.5121 | 0.2130 | 0.2380 |
| Tb927.11.14010 | 216.6509 | 177.7459 | 119.1922 | 109.3567 | 116.5310 | 75.8824 | 0.7687 | 1.3836 |
| Tb927.11.14020 | 29.5433 | 9.6079 | 27.0891 | 9.5439 | 12.0204 | 8.6230 | 1.1265 | 0.6204 |
| Tb927.11.14040 | 800.1312 | 646.1304 | 652.8481 | 618.3623 | 612.3722 | 547.1292 | 0.2399 | 0.7560 |

| | | | | | | | | |
|---|---|---|---|---|---|---|---|---|
| Tb927.11.14050 | 17.2336 | 79.2651 | 35.2159 | 37.7778 | 32.3883 | 33.1985 | 0.3542 | 0.1716 |
| Tb927.11.14060 | 253.5800 | 410.7372 | 379.2479 | 379.3682 | 427.3917 | 444.0843 | -0.2619 | 0.4926 |
| Tb927.11.14070 | 750.8923 | 468.3845 | 541.7827 | 380.9589 | 398.6764 | 470.8156 | 0.4946 | 1.4976 |
| Tb927.11.14080 | 140.3307 | 187.3538 | 173.3705 | 472.8185 | 457.4427 | 448.3958 | -1.4604 | 12.9165 |
| Tb927.11.14110 | 396.3727 | 338.6780 | 276.3092 | 358.2922 | 293.1640 | 316.4640 | 0.0659 | 0.0814 |
| Tb927.11.14120 | 1171.8844 | 927.1611 | 1159.4150 | 387.3215 | 368.6254 | 324.2247 | 1.5916 | 28.4484 |
| Tb927.11.14140 | 172.3359 | 91.2749 | 48.7604 | 57.6608 | 66.4461 | 56.9118 | 0.7907 | 0.8266 |
| Tb927.11.14170 | 140.3307 | 81.6670 | 86.6852 | 86.2924 | 86.8139 | 137.9680 | -0.0086 | 0.0051 |
| Tb927.11.14180 | 403.7585 | 396.3254 | 449.6796 | 403.2279 | 376.9729 | 328.9673 | 0.1705 | 0.3505 |
| Tb927.11.14190 | 297.8950 | 427.5510 | 495.7312 | 581.3798 | 489.4971 | 551.4407 | -0.4117 | 1.0919 |
| Tb927.11.1420 | 384.0630 | 259.4130 | 308.8161 | 217.9180 | 192.3263 | 184.5321 | 0.6788 | 2.2784 |
| Tb927.11.14200 | 86.1680 | 84.0690 | 70.4318 | 174.9707 | 148.5854 | 125.8958 | -0.8989 | 1.9438 |
| Tb927.11.14230 | 438.2257 | 593.2871 | 444.2618 | 308.1870 | 253.7638 | 279.8163 | 0.8119 | 4.2921 |
| Tb927.11.14240 | 292.9711 | 249.8051 | 287.1448 | 209.9648 | 233.7299 | 246.1866 | 0.2658 | 0.5353 |
| Tb927.11.14250 | 226.4987 | 201.7656 | 195.0418 | 192.8654 | 216.0332 | 207.8142 | 0.0159 | 0.0151 |
| Tb927.11.14280 | 418.5302 | 439.5609 | 465.9331 | 683.1810 | 675.4793 | 560.0637 | -0.5365 | 2.7252 |
| Tb927.11.14290 | 167.4121 | 177.7459 | 94.8120 | 223.4853 | 218.7044 | 195.7420 | -0.5305 | 0.9580 |
| Tb927.11.14300 | 113.2493 | 74.4611 | 116.4833 | 60.4444 | 28.7154 | 68.5528 | 0.9489 | 1.1604 |
| Tb927.11.14320 | 24.6194 | 36.0296 | 70.4318 | 44.1403 | 42.4053 | 11.6410 | 0.4088 | 0.1773 |
| Tb927.11.14330 | 1558.4093 | 2034.4702 | 1582.0055 | 180.9356 | 223.3790 | 191.4305 | 3.1178 | 106.3901 |
| Tb927.11.14360 | 251.1181 | 134.5104 | 327.7785 | 281.5437 | 335.5693 | 222.4733 | -0.2393 | 0.2434 |
| Tb927.11.14370 | 120.6352 | 21.6177 | 81.2674 | 37.3801 | 37.0629 | 18.5394 | 1.2619 | 1.0908 |
| Tb927.11.14380 | 179.7218 | 117.6966 | 181.4972 | 151.9064 | 188.3195 | 189.2748 | -0.1478 | 0.1534 |
| Tb927.11.14390 | 174.7979 | 232.9913 | 189.6239 | 205.9882 | 167.6177 | 192.2928 | 0.0802 | 0.0837 |
| Tb927.11.1440 | 103.4016 | 98.4808 | 143.5724 | 49.7076 | 35.0595 | 43.1150 | 1.4322 | 3.6873 |
| Tb927.11.14410 | 19.6955 | 4.8039 | 8.1267 | 8.3509 | 8.3475 | 3.4492 | 0.6933 | 0.1972 |
| Tb927.11.14420 | 790.2834 | 835.8862 | 725.9888 | 1348.0695 | 1411.3944 | 1306.8152 | -0.7885 | 11.8179 |
| Tb927.11.14430 | 369.2913 | 312.2563 | 227.5487 | 258.8771 | 219.3722 | 226.3537 | 0.3706 | 0.7424 |
| Tb927.11.14460 | 71.3963 | 62.4513 | 116.4833 | 240.5847 | 333.5659 | 252.6538 | -1.7330 | 7.3573 |
| Tb927.11.14470 | 721.3490 | 917.5533 | 742.2423 | 907.0639 | 1008.7113 | 890.7556 | -0.2363 | 0.8116 |
| Tb927.11.14480 | 290.5092 | 321.8642 | 268.1824 | 315.3449 | 238.7384 | 331.1231 | -0.0052 | 0.0053 |
| Tb927.11.14490 | 36.9291 | 55.2454 | 21.6713 | 96.2339 | 59.7681 | 109.0809 | -1.2088 | 1.5074 |
| Tb927.11.14495 | 118.1732 | 64.8532 | 65.0139 | 149.1227 | 134.2277 | 131.9319 | -0.7409 | 1.2101 |
| Tb927.11.14520 | 558.8609 | 415.5411 | 493.0223 | 586.1518 | 558.2805 | 517.3798 | -0.1802 | 0.4169 |
| Tb927.11.14540 | 9.8478 | 14.4118 | 13.5446 | 14.7134 | 13.6899 | 12.5033 | -0.1148 | 0.0290 |
| Tb927.11.14550 | 125.5590 | 148.9223 | 241.0933 | 193.2631 | 155.5973 | 173.3222 | -0.0230 | 0.0154 |
| Tb927.11.14595 | 174.7979 | 84.0690 | 132.7368 | 368.2337 | 321.5455 | 364.3216 | -1.4301 | 6.7111 |
| Tb927.11.14640 | 54.1627 | 93.6769 | 102.9387 | 43.7427 | 53.4240 | 36.2166 | 0.9064 | 1.1952 |
| Tb927.11.14690 | 615.4855 | 533.2378 | 552.6183 | 668.8652 | 623.3909 | 604.4721 | -0.1567 | 0.4259 |
| Tb927.11.14700 | 76.3202 | 110.4907 | 173.3705 | 85.8947 | 63.7749 | 58.6364 | 0.7855 | 1.0598 |
| Tb927.11.14705 | 760.7401 | 756.6211 | 799.1295 | 775.4382 | 792.0103 | 810.1306 | -0.0381 | 0.0819 |
| Tb927.11.14720 | 19.6955 | 9.6079 | 46.0515 | 27.4386 | 10.6848 | 30.1805 | 0.1334 | 0.0370 |
| Tb927.11.14730 | 110.7874 | 225.7854 | 230.2576 | 170.9941 | 132.8921 | 197.8978 | 0.1753 | 0.1537 |
| Tb927.11.14740 | 541.6273 | 797.4547 | 666.3927 | 733.2862 | 723.2270 | 715.2776 | -0.1144 | 0.2283 |
| Tb927.11.14760 | 32.0052 | 110.4907 | 216.7131 | 33.4035 | 83.8088 | 53.4626 | 1.0686 | 0.8768 |
| Tb927.11.14770 | 56.6247 | 40.8335 | 35.2159 | 42.5497 | 37.0629 | 41.8215 | 0.1314 | 0.0670 |
| Tb927.11.14780 | 179.7218 | 91.2749 | 94.8120 | 105.7777 | 91.1546 | 88.3857 | 0.3603 | 0.3658 |
| Tb927.11.14800 | 64.0105 | 76.8631 | 130.0278 | 105.7777 | 108.8513 | 122.8777 | -0.3237 | 0.3148 |
| Tb927.11.14810 | 893.6850 | 840.6902 | 953.5375 | 823.1575 | 852.7801 | 710.9661 | 0.1699 | 0.5205 |
| Tb927.11.14820 | 113.2493 | 124.9025 | 75.8496 | 55.2748 | 36.3951 | 34.9231 | 1.3144 | 2.5930 |
| Tb927.11.14830 | 68.9344 | 117.6966 | 94.8120 | 141.9648 | 164.9465 | 158.2320 | -0.7241 | 1.3856 |
| Tb927.11.14840 | 32.0052 | 7.2059 | 5.4178 | 54.0818 | 33.0561 | 58.6364 | -1.6972 | 1.3392 |
| Tb927.11.14850 | 1932.6245 | 1712.6060 | 1796.0096 | 1943.7652 | 2222.4371 | 2040.6323 | -0.1902 | 0.9909 |
| Tb927.11.14870 | 982.3149 | 905.5434 | 986.0445 | 1001.7071 | 1001.0316 | 878.6834 | -0.0047 | 0.0083 |
| Tb927.11.14910 | 2.4619 | 24.0197 | 27.0891 | 111.7426 | 112.1903 | 110.3744 | -2.6528 | 5.6566 |
| Tb927.11.14930 | 68.9344 | 72.0592 | 67.7228 | 30.6199 | 37.3968 | 28.4559 | 1.1116 | 1.7465 |
| Tb927.11.14960 | 46.7769 | 45.6375 | 51.4694 | 36.9824 | 55.4274 | 43.1150 | 0.0833 | 0.0400 |
| Tb927.11.15000 | 76.3202 | 151.3242 | 181.4972 | 217.5204 | 188.3195 | 240.1505 | -0.6621 | 1.1110 |
| Tb927.11.15010 | 438.2257 | 480.3944 | 647.4303 | 318.1285 | 396.0052 | 399.6759 | 0.4893 | 1.5146 |
| Tb927.11.15030 | 349.5958 | 393.9234 | 322.3607 | 390.5027 | 441.7494 | 317.7574 | -0.1091 | 0.1558 |
| Tb927.11.15040 | 113.2493 | 81.6670 | 62.3050 | 53.2865 | 62.4393 | 40.5281 | 0.7202 | 0.8546 |
| Tb927.11.15060 | 14.7717 | 2.4020 | 8.1267 | 7.5556 | 8.6814 | 10.3476 | -0.0732 | 0.0143 |
| Tb927.11.15070 | 187.1076 | 122.5006 | 176.0794 | 99.8128 | 147.5837 | 163.8369 | 0.2386 | 0.2429 |
| Tb927.11.15080 | 521.9317 | 240.1972 | 308.8161 | 318.5262 | 193.3280 | 219.0241 | 0.5518 | 0.8687 |
| Tb927.11.15090 | 923.2283 | 792.6507 | 983.3356 | 910.2452 | 912.2142 | 897.2228 | -0.0125 | 0.0208 |
| Tb927.11.15130 | 130.4829 | 175.3439 | 165.2437 | 160.2572 | 142.2413 | 145.7287 | 0.0716 | 0.0666 |
| Tb927.11.15150 | 435.7638 | 420.3451 | 357.5766 | 378.1753 | 454.7715 | 444.9466 | -0.0729 | 0.1097 |
| Tb927.11.15170 | 160.0262 | 216.1775 | 186.9150 | 214.3391 | 226.7180 | 186.6879 | -0.1568 | 0.2016 |
| Tb927.11.15180 | 214.1890 | 273.8248 | 268.1824 | 223.0876 | 227.0519 | 288.0081 | 0.0351 | 0.0327 |
| Tb927.11.15220 | 93.5538 | 91.2749 | 89.3941 | 49.7076 | 28.0476 | 64.6725 | 0.9490 | 1.2232 |

| | | | | | | | | |
|---|---|---|---|---|---|---|---|---|
| Tb927.11.15255 | 216.6509 | 199.3637 | 140.8635 | 138.7836 | 159.9380 | 146.5909 | 0.3255 | 0.4942 |
| Tb927.11.15270 | 44.3150 | 24.0197 | 43.3426 | 108.1637 | 73.7919 | 49.5822 | -1.0565 | 1.1173 |
| Tb927.11.15280 | 4.9239 | 4.8039 | 18.9624 | 25.4503 | 42.0714 | 37.9412 | -1.9049 | 1.4066 |
| Tb927.11.15290 | 110.7874 | 134.5104 | 78.5585 | 169.8011 | 191.9924 | 138.8303 | -0.6241 | 1.0584 |
| Tb927.11.15350 | 24.6194 | 50.4414 | 102.9387 | 55.2748 | 57.7647 | 69.8463 | -0.0470 | 0.0183 |
| Tb927.11.15370 | 12.3097 | 52.8434 | 59.5961 | 28.6316 | 28.7154 | 13.3656 | 0.8135 | 0.4590 |
| Tb927.11.15375 | 88.6299 | 103.2848 | 186.9150 | 22.6667 | 11.0187 | 18.5394 | 2.8604 | 9.0676 |
| Tb927.11.15390 | 86.1680 | 60.0493 | 94.8120 | 45.3333 | 52.7562 | 39.6658 | 0.8021 | 1.0713 |
| Tb927.11.1540 | 27.0814 | 50.4414 | 73.1407 | 64.8187 | 80.1360 | 35.3543 | -0.2664 | 0.1379 |
| Tb927.11.15430 | 24.6194 | 4.8039 | 43.3426 | 4.3743 | 6.3441 | 0.4311 | 2.6874 | 1.4548 |
| Tb927.11.15470 | 625.3333 | 819.0724 | 967.0821 | 664.4909 | 794.0137 | 690.2709 | 0.1646 | 0.3357 |
| Tb927.11.15480 | 51.7008 | 33.6276 | 54.1783 | 48.5146 | 26.7120 | 19.4017 | 0.5570 | 0.3485 |
| Tb927.11.155 | 659.8005 | 739.8073 | 685.3551 | 696.7014 | 778.3204 | 792.4534 | -0.1207 | 0.3191 |
| Tb927.11.1550 | 39.3911 | 36.0296 | 56.8872 | 13.1228 | 18.0306 | 6.0361 | 1.8202 | 1.9499 |
| Tb927.11.15500 | 118.1732 | 105.6868 | 75.8496 | 389.3098 | 374.9695 | 393.2087 | -1.9430 | 16.0321 |
| Tb927.11.15530 | 233.8845 | 237.7952 | 181.4972 | 16.7017 | 32.7222 | 15.5214 | 3.3208 | 19.4895 |
| Tb927.11.15540 | 248.6562 | 273.8248 | 214.0042 | 123.2748 | 120.8717 | 147.4532 | 0.9143 | 3.5630 |
| Tb927.11.15550 | 901.0708 | 1037.6519 | 1088.9832 | 991.7656 | 1081.8353 | 1006.7349 | -0.0260 | 0.0503 |
| Tb927.11.15560 | 120.6352 | 153.7262 | 162.5348 | 145.1461 | 168.6194 | 153.4893 | -0.0991 | 0.0974 |
| Tb927.11.15580 | 93.5538 | 40.8335 | 43.3426 | 91.8596 | 105.5123 | 111.6678 | -0.7951 | 0.9746 |
| Tb927.11.15590 | 83.7060 | 98.4808 | 8.1267 | 48.9123 | 59.7681 | 40.0969 | 0.3611 | 0.1570 |
| Tb927.11.1560 | 189.5695 | 247.4031 | 322.3607 | 247.3449 | 294.1657 | 289.7327 | -0.1340 | 0.1621 |
| Tb927.11.15610 | 14.7717 | 52.8434 | 46.0515 | 16.3041 | 39.4002 | 44.4084 | 0.1819 | 0.0657 |
| Tb927.11.15620 | 22.1575 | 12.0099 | 16.2535 | 59.6491 | 32.0544 | 49.1511 | -1.4817 | 1.3880 |
| Tb927.11.15650 | 41.8530 | 79.2651 | 43.3426 | 41.3567 | 48.0816 | 62.5167 | 0.1195 | 0.0608 |
| Tb927.11.15675 | 64.0105 | 24.0197 | 27.0891 | 42.9473 | 13.0221 | 32.3362 | 0.3870 | 0.1648 |
| Tb927.11.15740 | 517.0078 | 595.6890 | 471.3509 | 431.4618 | 427.7256 | 365.6151 | 0.3722 | 1.2722 |
| Tb927.11.15750 | 9084.5663 | 7703.1238 | 8990.8838 | 8069.3295 | 8243.3182 | 8758.8093 | 0.0399 | 0.1336 |
| Tb927.11.15770 | 125.5590 | 141.7163 | 83.9763 | 176.5613 | 134.5616 | 155.6451 | -0.4046 | 0.5439 |
| Tb927.11.15790 | 24.6194 | 72.0592 | 37.9248 | 49.3099 | 48.0816 | 40.0969 | -0.0269 | 0.0112 |
| Tb927.11.1580 | 36.9291 | 33.6276 | 18.9624 | 10.3392 | 7.3458 | 10.7787 | 1.6618 | 1.4757 |
| Tb927.11.15800 | 2343.7689 | 2534.0803 | 2394.6795 | 1949.3324 | 2217.4286 | 2017.7813 | 0.2337 | 1.6221 |
| Tb927.11.15810 | 169.8740 | 293.0406 | 273.6003 | 336.0232 | 265.1164 | 309.1344 | -0.3059 | 0.4889 |
| Tb927.11.15820 | 66.4724 | 67.2552 | 162.5348 | 134.0116 | 128.8853 | 158.2320 | -0.5154 | 0.5406 |
| Tb927.11.15850 | 29.5433 | 7.2059 | 56.8872 | 38.5731 | 38.7324 | 31.9051 | -0.2346 | 0.0877 |
| Tb927.11.15870 | 216.6509 | 300.2465 | 306.1072 | 254.1051 | 246.7520 | 303.5295 | 0.0325 | 0.0302 |
| Tb927.11.1590 | 411.1443 | 312.2563 | 333.1964 | 394.4793 | 368.9593 | 318.1886 | -0.0338 | 0.0382 |
| Tb927.11.15930 | 73.8583 | 40.8335 | 70.4318 | 21.4737 | 19.0323 | 54.3249 | 0.9670 | 0.7773 |
| Tb927.11.15970 | 2.4619 | 2.4020 | 2.7089 | 2.7836 | 10.0170 | 3.0180 | -1.0704 | 0.2026 |
| Tb927.11.15980 | 696.7296 | 631.7186 | 490.3133 | 948.8183 | 927.9075 | 841.1734 | -0.5773 | 3.3462 |
| Tb927.11.1600 | 265.8897 | 341.0800 | 254.6379 | 283.1344 | 224.3807 | 327.2427 | 0.0485 | 0.0470 |
| Tb927.11.16020 | 1398.3831 | 1597.3113 | 991.4623 | 1330.5725 | 1316.2330 | 1537.0492 | -0.0677 | 0.1088 |
| Tb927.11.16030 | 549.0131 | 535.6397 | 734.1156 | 524.5144 | 514.8735 | 547.5603 | 0.1943 | 0.4656 |
| Tb927.11.16040 | 603.1758 | 674.9541 | 671.8105 | 663.2979 | 685.1624 | 786.8485 | -0.1309 | 0.3250 |
| Tb927.11.16060 | 4.9239 | 12.0099 | 13.5446 | 20.6784 | 24.0408 | 26.3001 | -1.2267 | 0.6795 |
| Tb927.11.16070 | 347.1338 | 269.0209 | 165.2437 | 386.9238 | 340.2439 | 306.5475 | -0.4002 | 0.6713 |
| Tb927.11.16080 | 9.8478 | 2.4020 | 35.2159 | 81.9181 | 53.0901 | 58.6364 | -2.0560 | 2.0030 |
| Tb927.11.16090 | 36.9291 | 50.4414 | 21.6713 | 29.0292 | 37.0629 | 54.7560 | -0.1399 | 0.0592 |
| Tb927.11.16110 | 17.2336 | 16.8138 | 10.8357 | 33.4035 | 72.4563 | 31.9051 | -1.6139 | 1.3836 |
| Tb927.11.16130 | 36.9291 | 33.6276 | 24.3802 | 66.8070 | 48.7494 | 61.6544 | -0.8945 | 0.9214 |
| Tb927.11.16150 | 598.2519 | 574.0713 | 598.6699 | 90.2690 | 111.1886 | 128.9138 | 2.4232 | 38.9391 |
| Tb927.11.16170 | 9.8478 | 60.0493 | 27.0891 | 79.1345 | 35.7273 | 53.0314 | -0.7863 | 0.4677 |
| Tb927.11.16180 | 805.0551 | 980.0045 | 696.1908 | 834.6897 | 770.6407 | 678.1987 | 0.1213 | 0.2434 |
| Tb927.11.1620 | 34.4672 | 21.6177 | 13.5446 | 54.0818 | 46.4121 | 40.9592 | -1.0148 | 0.8670 |
| Tb927.11.16200 | 54.1627 | 19.2158 | 27.0891 | 52.8889 | 62.4393 | 67.6905 | -0.8637 | 0.7742 |
| Tb927.11.16210 | 44.3150 | 19.2158 | 16.2535 | 13.1228 | 10.0170 | 0.4311 | 1.7565 | 0.7865 |
| Tb927.11.16230 | 514.5459 | 737.4054 | 690.7729 | 372.2103 | 354.9355 | 428.9941 | 0.7491 | 4.1081 |
| Tb927.11.16290 | 507.1601 | 374.7076 | 357.5766 | 365.4501 | 316.2031 | 273.7802 | 0.3763 | 0.8807 |
| Tb927.11.16310 | 251.1181 | 343.4820 | 308.8161 | 241.7777 | 297.5047 | 255.6719 | 0.1839 | 0.2967 |
| Tb927.11.16330 | 29.5433 | 28.8237 | 40.6337 | 4.7719 | 8.6814 | 1.7246 | 2.6868 | 2.6987 |
| Tb927.11.16340 | 366.8294 | 449.1687 | 379.2479 | 339.2045 | 307.8556 | 319.4820 | 0.3078 | 0.8659 |
| Tb927.11.16370 | 420.9921 | 348.2859 | 341.3231 | 322.9004 | 346.2541 | 330.2608 | 0.1529 | 0.2959 |
| Tb927.11.16390 | 366.8294 | 348.2859 | 241.0933 | 379.7659 | 419.3781 | 393.6398 | -0.3157 | 0.7144 |
| Tb927.11.164 | 118.1732 | 76.8631 | 56.8872 | 120.8888 | 165.6143 | 152.6270 | -0.7974 | 1.2959 |
| Tb927.11.16400 | 49.2388 | 67.2552 | 62.3050 | 10.3392 | 18.0306 | 26.3001 | 1.7117 | 2.3662 |
| Tb927.11.16410 | 113.2493 | 192.1578 | 148.9902 | 130.4327 | 204.0128 | 165.5615 | -0.1378 | 0.1188 |
| Tb927.11.16420 | 199.4173 | 194.5597 | 319.6518 | 194.0584 | 257.1028 | 256.1030 | 0.0087 | 0.0070 |
| Tb927.11.16440 | 27.0814 | 14.4118 | 40.6337 | 8.3509 | 7.0119 | 3.8803 | 2.0830 | 1.7186 |
| Tb927.11.16480 | 155.1024 | 240.1972 | 260.0557 | 104.9824 | 67.1139 | 125.4646 | 1.1401 | 2.7991 |
| Tb927.11.16490 | 81.2441 | 62.4513 | 89.3941 | 195.6490 | 193.6619 | 205.6585 | -1.3563 | 5.2368 |

| | | | | | | | | |
|---|---|---|---|---|---|---|---|---|
| Tb927.11.16500 | 219.1128 | 254.6090 | 333.1964 | 283.9297 | 239.7401 | 296.6311 | -0.0262 | 0.0234 |
| Tb927.11.16520 | 452.9973 | 413.1392 | 558.0362 | 564.2804 | 496.5090 | 682.0791 | -0.2928 | 0.6950 |
| Tb927.11.16550 | 73.8583 | 38.4316 | 24.3802 | 619.1576 | 483.4869 | 613.9574 | -3.6383 | 33.5696 |
| Tb927.11.16570 | 128.0210 | 153.7262 | 54.1783 | 134.4093 | 109.1852 | 106.4940 | -0.0532 | 0.0285 |
| Tb927.11.16575 | 105.8635 | 14.4118 | 43.3426 | 73.5672 | 52.7562 | 75.8824 | -0.3047 | 0.1394 |
| Tb927.11.16590 | 12.3097 | 7.2059 | 10.8357 | 7.5556 | 27.0459 | 12.9345 | -0.6533 | 0.2136 |
| Tb927.11.16600 | 39.3911 | 24.0197 | 37.9248 | 46.9240 | 52.7562 | 48.2888 | -0.5504 | 0.4276 |
| Tb927.11.16615 | 864.1417 | 955.9848 | 910.1949 | 1019.6019 | 993.0180 | 943.3559 | -0.1145 | 0.3681 |
| Tb927.11.167 | 118.1732 | 314.6583 | 151.6992 | 111.3450 | 223.7129 | 178.0649 | 0.1896 | 0.1300 |
| Tb927.11.1670 | 726.2729 | 386.7175 | 555.3273 | 373.0057 | 410.6968 | 416.0596 | 0.4751 | 1.2064 |
| Tb927.11.16710 | 105.8635 | 132.1085 | 151.6992 | 71.9766 | 42.7392 | 55.1872 | 1.1976 | 2.6919 |
| Tb927.11.16720 | 113.2493 | 45.6375 | 75.8496 | 68.7953 | 108.8513 | 80.1939 | -0.1374 | 0.0804 |
| Tb927.11.16730 | 120.6352 | 153.7262 | 138.1546 | 85.4970 | 98.5004 | 72.4332 | 0.6845 | 1.3001 |
| Tb927.11.16760 | 817.3648 | 907.9454 | 812.6740 | 704.2570 | 762.9610 | 823.4962 | 0.1488 | 0.4447 |
| Tb927.11.16770 | 64.0105 | 184.9518 | 21.6713 | 129.6374 | 105.8462 | 106.4940 | -0.3312 | 0.1696 |
| Tb927.11.16780 | 297.8950 | 398.7273 | 395.5014 | 69.5906 | 78.8004 | 85.3677 | 2.2239 | 23.1231 |
| Tb927.11.16790 | 1799.6797 | 1998.4406 | 1852.8968 | 1137.3094 | 1243.7767 | 1125.7323 | 0.6882 | 11.7906 |
| Tb927.11.16800 | 108.3255 | 86.4710 | 127.3189 | 68.0000 | 30.7188 | 46.1330 | 1.1530 | 1.8209 |
| Tb927.11.16830 | 54.1627 | 64.8532 | 24.3802 | 123.2748 | 114.1937 | 137.9680 | -1.3769 | 2.7735 |
| Tb927.11.16840 | 684.4199 | 379.5116 | 682.6462 | 455.7191 | 536.9109 | 540.6619 | 0.1862 | 0.2797 |
| Tb927.11.16860 | 716.4252 | 821.4744 | 828.9275 | 628.7015 | 685.1624 | 669.1446 | 0.2546 | 1.0367 |
| Tb927.11.16870 | 297.8950 | 204.1676 | 376.5390 | 190.8771 | 152.2583 | 178.4960 | 0.7496 | 1.9799 |
| Tb927.11.16880 | 29.5433 | 21.6177 | 18.9624 | 17.0994 | 38.3985 | 22.8509 | -0.1602 | 0.0567 |
| Tb927.11.1690 | 4554.5929 | 4597.3742 | 4903.1334 | 6125.1667 | 6315.7147 | 6041.7029 | -0.3956 | 8.6334 |
| Tb927.11.16910 | 347.1338 | 338.6780 | 417.1727 | 466.8536 | 453.1020 | 456.1565 | -0.3217 | 1.0166 |
| Tb927.11.16915 | 204.3412 | 108.0887 | 224.8398 | 158.2689 | 178.6364 | 164.2681 | 0.0962 | 0.0797 |
| Tb927.11.16920 | 814.9028 | 600.4930 | 758.4958 | 2405.8468 | 2389.3870 | 2405.3850 | -1.7292 | 51.8449 |
| Tb927.11.16950 | 105.8635 | 132.1085 | 159.8259 | 228.6549 | 222.7112 | 241.4439 | -0.8040 | 2.4547 |
| Tb927.11.16970 | 209.2651 | 240.1972 | 140.8635 | 90.6666 | 118.5344 | 92.6972 | 0.9696 | 2.5814 |
| Tb927.11.16980 | 300.3569 | 285.8347 | 414.4638 | 1742.1512 | 1593.0359 | 1631.4710 | -2.3168 | 59.2966 |
| Tb927.11.16990 | 172.3359 | 96.0789 | 94.8120 | 108.9590 | 123.5429 | 139.6926 | -0.0328 | 0.0206 |
| Tb927.11.17000 | 342.2100 | 377.1096 | 384.6657 | 270.8069 | 305.5183 | 316.4640 | 0.3058 | 0.8210 |
| Tb927.11.17010 | 100.9396 | 57.6473 | 43.3426 | 90.2690 | 105.5123 | 83.6431 | -0.4646 | 0.4379 |
| Tb927.11.17015 | 68.9344 | 50.4414 | 40.6337 | 186.9005 | 184.3127 | 152.6270 | -1.7063 | 5.9206 |
| Tb927.11.17016 | 71.3963 | 16.8138 | 35.2159 | 72.7719 | 46.0782 | 71.1397 | -0.6213 | 0.4172 |
| Tb927.11.1710 | 401.2966 | 391.5214 | 417.1727 | 189.6841 | 244.7486 | 241.0128 | 0.8403 | 4.5014 |
| Tb927.11.1730 | 140.3307 | 204.1676 | 135.4457 | 209.1695 | 242.0774 | 222.4733 | -0.4861 | 0.9767 |
| Tb927.11.1750 | 315.1286 | 295.4425 | 257.3468 | 173.3800 | 187.6517 | 190.1371 | 0.6567 | 2.5146 |
| Tb927.11.1760 | 36.9291 | 50.4414 | 97.5209 | 9.9415 | 25.3764 | 6.8984 | 2.1180 | 2.3908 |
| Tb927.11.1770 | 24.6194 | 24.0197 | 21.6713 | 38.5731 | 19.3662 | 22.4198 | -0.1903 | 0.0717 |
| Tb927.11.17720 | 9.8478 | 31.2256 | 18.9624 | 2.7836 | 0.3339 | 1.2934 | 3.7874 | 2.7816 |
| Tb927.11.17860 | 24.6194 | 16.8138 | 2.7089 | 40.1637 | 26.0442 | 28.8870 | -1.0915 | 0.6076 |
| Tb927.11.1790 | 4.9239 | 4.8039 | 29.7980 | 15.5088 | 13.0221 | 13.7968 | -0.1186 | 0.0257 |
| Tb927.11.1810 | 246.1942 | 305.0504 | 268.1824 | 450.1518 | 521.8854 | 444.9466 | -0.7899 | 4.3595 |
| Tb927.11.1820 | 275.7375 | 247.4031 | 214.0042 | 210.3625 | 207.6857 | 194.0174 | 0.2699 | 0.5098 |
| Tb927.11.18230 | 2.4619 | 14.4118 | 5.4178 | 11.5322 | 6.0102 | 3.0180 | 0.1231 | 0.0207 |
| Tb927.11.18330 | 61.5486 | 86.4710 | 54.1783 | 22.2690 | 18.6984 | 14.6591 | 1.8636 | 3.5852 |
| Tb927.11.1840 | 265.8897 | 165.7361 | 333.1964 | 321.3098 | 317.2048 | 232.8209 | -0.1921 | 0.2154 |
| Tb927.11.18470 | 160.0262 | 184.9518 | 167.9526 | 18.2924 | 26.7120 | 29.7493 | 2.7794 | 16.6367 |
| Tb927.11.18680 | 51.7008 | 24.0197 | 51.4694 | 73.5672 | 78.1326 | 75.8824 | -0.8456 | 0.9749 |
| Tb927.11.1870 | 2.4619 | 7.2059 | 24.3802 | 13.1228 | 12.6882 | 11.6410 | -0.1564 | 0.0333 |
| Tb927.11.1880 | 19.6955 | 40.8335 | 81.2674 | 87.0877 | 77.7987 | 98.7333 | -0.9049 | 0.9027 |
| Tb927.11.18800 | 12.3097 | 21.6177 | 13.5446 | 9.9415 | 7.0119 | 4.7426 | 1.1315 | 0.5149 |
| Tb927.11.1890 | 622.8714 | 751.8172 | 620.3412 | 897.5200 | 850.7767 | 887.3064 | -0.4001 | 2.2448 |
| Tb927.11.1910 | 1125.1075 | 941.5730 | 929.1573 | 991.7656 | 860.4598 | 939.4755 | 0.1027 | 0.2606 |
| Tb927.11.19130 | 22.1575 | 40.8335 | 8.1267 | 2.3860 | 5.6763 | 3.4492 | 2.6267 | 1.9647 |
| Tb927.11.1920 | 66.4724 | 146.5203 | 97.5209 | 77.1462 | 103.5089 | 63.8102 | 0.3451 | 0.2912 |
| Tb927.11.19380 | 2.4619 | 16.8138 | 2.7089 | 0.7953 | 2.0034 | 7.3295 | 1.1357 | 0.2429 |
| Tb927.11.19450 | 2.4619 | 12.0099 | 5.4178 | 0.3977 | 0.6678 | 1.7246 | 2.8535 | 0.8797 |
| Tb927.11.1950 | 49.2388 | 28.8237 | 43.3426 | 61.6374 | 48.7494 | 40.5281 | -0.3167 | 0.1986 |
| Tb927.11.1960 | 157.5643 | 52.8434 | 59.5961 | 110.9473 | 45.7443 | 79.7627 | 0.1942 | 0.0963 |
| Tb927.11.1970 | 88.6299 | 144.1183 | 157.1170 | 202.8069 | 183.9788 | 182.8075 | -0.5497 | 0.9996 |
| Tb927.11.1980 | 467.7690 | 341.0800 | 446.9707 | 892.7481 | 1037.7606 | 867.4735 | -1.1578 | 11.9685 |
| Tb927.11.20060 | 100.9396 | 117.6966 | 62.3050 | 10.7368 | 16.3611 | 8.6230 | 2.9699 | 8.9051 |
| Tb927.11.20100 | 108.3255 | 88.8730 | 108.3565 | 4.7719 | 6.3441 | 10.7787 | 3.8121 | 15.2948 |
| Tb927.11.2020 | 56.6247 | 213.7755 | 146.2813 | 54.4795 | 38.7324 | 28.8870 | 1.7708 | 3.0900 |
| Tb927.11.20240 | 374.2152 | 201.7656 | 232.9666 | 53.2865 | 28.3815 | 18.5394 | 3.0127 | 12.8266 |
| Tb927.11.2030 | 184.6457 | 230.5893 | 314.2340 | 175.7660 | 210.0230 | 260.8457 | 0.1714 | 0.1907 |
| Tb927.11.20300 | 157.5643 | 129.7065 | 178.7883 | 37.3801 | 62.7732 | 46.1330 | 1.6669 | 5.6153 |
| Tb927.11.2050 | 76.3202 | 52.8434 | 89.3941 | 170.9941 | 187.6517 | 161.2500 | -1.2568 | 3.7516 |

| | | | | | | | | |
|---|---|---|---|---|---|---|---|---|
| Tb927.11.2060 | 56.6247 | 48.0394 | 75.8496 | 184.9122 | 197.3348 | 155.2139 | -1.5816 | 5.4498 |
| Tb927.11.20730 | 179.7218 | 165.7361 | 143.5724 | 233.4268 | 203.0111 | 219.4553 | -0.4210 | 0.8842 |
| Tb927.11.2090 | 83.7060 | 28.8237 | 5.4178 | 37.7778 | 77.7987 | 42.2527 | -0.4148 | 0.1608 |
| Tb927.11.210 | 150.1785 | 100.8828 | 148.9902 | 105.3801 | 72.1224 | 97.8710 | 0.5381 | 0.7626 |
| Tb927.11.2120 | 7.3858 | 38.4316 | 27.0891 | 37.7778 | 45.7443 | 54.3249 | -0.9181 | 0.6285 |
| Tb927.11.2130 | 317.5905 | 451.5707 | 338.6142 | 375.7893 | 344.9185 | 367.3397 | 0.0279 | 0.0300 |
| Tb927.11.2140 | 86.1680 | 96.0789 | 56.8872 | 61.2397 | 48.4155 | 62.9479 | 0.4764 | 0.4788 |
| Tb927.11.2180 | 196.9554 | 139.3144 | 121.9011 | 122.0818 | 135.8972 | 155.6451 | 0.1503 | 0.1449 |
| Tb927.11.2190 | 14.7717 | 7.2059 | 8.1267 | 42.1520 | 45.0765 | 34.9231 | -2.0182 | 1.9640 |
| Tb927.11.220 | 839.5223 | 977.6026 | 758.4958 | 597.6839 | 600.0179 | 792.4534 | 0.3737 | 1.2695 |
| Tb927.11.2200 | 411.1443 | 300.2465 | 463.2242 | 457.3097 | 364.2847 | 450.9827 | -0.1175 | 0.1649 |
| Tb927.11.2220 | 59.0866 | 21.6177 | 5.4178 | 50.1052 | 58.4325 | 80.6250 | -1.1251 | 0.7885 |
| Tb927.11.2230 | 359.4435 | 401.1293 | 314.2340 | 451.7425 | 359.6101 | 445.8089 | -0.2234 | 0.4580 |
| Tb927.11.2235 | 39.3911 | 28.8237 | 51.4694 | 82.3158 | 61.4376 | 96.1464 | -1.0087 | 1.2646 |
| Tb927.11.2240 | 14.7717 | 14.4118 | 10.8357 | 14.7134 | 23.3730 | 23.7132 | -0.6231 | 0.2706 |
| Tb927.11.2245 | 76.3202 | 81.6670 | 146.2813 | 89.0760 | 148.5854 | 71.5709 | -0.0300 | 0.0145 |
| Tb927.11.2260 | 73.8583 | 127.3045 | 121.9011 | 292.6782 | 167.2838 | 230.6652 | -1.0966 | 2.6327 |
| Tb927.11.230 | 32.0052 | 16.8138 | 13.5446 | 2.3860 | 1.6695 | 1.2934 | 3.5446 | 3.1961 |
| Tb927.11.2300 | 73.8583 | 144.1183 | 111.0655 | 60.4444 | 64.4427 | 70.7086 | 0.7516 | 1.1273 |
| Tb927.11.2310 | 886.2992 | 1176.9662 | 1278.6072 | 981.4264 | 1012.3842 | 960.1707 | 0.1768 | 0.4836 |
| Tb927.11.2330 | 22.1575 | 7.2059 | 5.4178 | 26.6433 | 37.7307 | 19.8329 | -1.2689 | 0.6969 |
| Tb927.11.2350 | 241.2703 | 281.0307 | 249.2200 | 165.0292 | 232.0604 | 183.2387 | 0.4103 | 0.8442 |
| Tb927.11.2360 | 573.6325 | 408.3352 | 471.3509 | 412.7717 | 451.4325 | 397.9513 | 0.2029 | 0.4427 |
| Tb927.11.2410 | 3153.7478 | 3787.9097 | 3210.0625 | 3536.7936 | 3790.4305 | 3423.3298 | -0.0823 | 0.2940 |
| Tb927.11.2420 | 39.3911 | 31.2256 | 24.3802 | 69.5906 | 70.7868 | 46.5642 | -0.9734 | 1.0206 |
| Tb927.11.2460 | 4.9239 | 45.6375 | 43.3426 | 101.0058 | 105.8462 | 110.8055 | -1.7627 | 2.4951 |
| Tb927.11.250 | 14.7717 | 33.6276 | 2.7089 | 74.7602 | 53.7579 | 66.3971 | -1.9091 | 2.0400 |
| Tb927.11.2520 | 7.3858 | 62.4513 | 43.3426 | 32.2105 | 50.0850 | 54.3249 | -0.2714 | 0.1077 |
| Tb927.11.2540 | 196.9554 | 177.7459 | 167.9526 | 339.2045 | 401.6815 | 306.5475 | -0.9484 | 4.3545 |
| Tb927.11.2560 | 529.3176 | 401.1293 | 541.7827 | 481.9647 | 517.8786 | 613.5262 | -0.1333 | 0.2347 |
| Tb927.11.2570 | 4.9239 | 24.0197 | 18.9624 | 17.0994 | 11.3526 | 10.7787 | 0.2876 | 0.0844 |
| Tb927.11.260 | 2.4619 | 2.4020 | 8.1267 | 18.2924 | 25.0425 | 11.2099 | -2.0983 | 0.9668 |
| Tb927.11.2600 | 56.6247 | 69.6572 | 83.9763 | 260.4677 | 168.6194 | 147.8844 | -1.4598 | 3.9175 |
| Tb927.11.2640 | 12.3097 | 9.6079 | 40.6337 | 57.2631 | 51.7545 | 69.8463 | -1.5361 | 1.5182 |
| Tb927.11.2650 | 49.2388 | 100.8828 | 102.9387 | 54.4795 | 54.0918 | 63.8102 | 0.5525 | 0.5616 |
| Tb927.11.2660 | 625.3333 | 674.9541 | 826.2186 | 1022.3855 | 973.9857 | 1065.8024 | -0.5281 | 3.5243 |
| Tb927.11.2670 | 71.3963 | 26.4217 | 29.7980 | 76.3508 | 45.4104 | 61.6544 | -0.5196 | 0.3491 |
| Tb927.11.2690 | 96.0157 | 57.6473 | 67.7228 | 117.7075 | 104.8445 | 74.5889 | -0.4250 | 0.4169 |
| Tb927.11.270 | 467.7690 | 502.0121 | 419.8816 | 564.2804 | 509.5311 | 607.0590 | -0.2723 | 0.8244 |
| Tb927.11.2720 | 233.8845 | 245.0011 | 265.4735 | 173.3800 | 209.3552 | 200.9158 | 0.3494 | 0.7508 |
| Tb927.11.2780 | 39.3911 | 26.4217 | 21.6713 | 48.1169 | 56.4291 | 38.8035 | -0.7094 | 0.5487 |
| Tb927.11.280 | 391.4488 | 590.8851 | 549.9094 | 387.7191 | 394.3357 | 420.3711 | 0.3495 | 0.9579 |
| Tb927.11.2810 | 263.4278 | 281.0307 | 365.7033 | 288.3040 | 249.0892 | 314.7394 | 0.0931 | 0.1154 |
| Tb927.11.2820 | 137.8688 | 295.4425 | 222.1309 | 221.0993 | 222.0434 | 212.1257 | 0.0010 | 0.0009 |
| Tb927.11.2825 | 96.0157 | 55.2454 | 46.0515 | 79.9298 | 58.0986 | 51.7380 | 0.0596 | 0.0276 |
| Tb927.11.2830 | 406.2204 | 465.9825 | 463.2242 | 397.2630 | 443.4189 | 403.5563 | 0.1011 | 0.1924 |
| Tb927.11.2840 | 61.5486 | 52.8434 | 37.9248 | 59.2514 | 49.7511 | 64.2413 | -0.1801 | 0.1097 |
| Tb927.11.2860 | 113.2493 | 187.3538 | 165.2437 | 194.8537 | 185.9822 | 213.4192 | -0.3510 | 0.5378 |
| Tb927.11.2880 | 224.0367 | 276.2268 | 325.0696 | 230.6432 | 229.0553 | 179.3583 | 0.3662 | 0.7067 |
| Tb927.11.290 | 364.3674 | 232.9913 | 151.6992 | 218.7133 | 221.7095 | 202.6404 | 0.2229 | 0.2380 |
| Tb927.11.2910 | 224.0367 | 230.5893 | 360.2855 | 222.2923 | 235.7333 | 197.8978 | 0.3087 | 0.4986 |
| Tb927.11.2930 | 108.3255 | 151.3242 | 102.9387 | 108.9590 | 66.4461 | 76.3135 | 0.5298 | 0.6569 |
| Tb927.11.2950 | 243.7323 | 252.2070 | 219.4220 | 213.9414 | 253.0960 | 239.2882 | 0.0194 | 0.0193 |
| Tb927.11.2960 | 219.1128 | 117.6966 | 159.8259 | 116.9122 | 148.9193 | 118.5662 | 0.3682 | 0.4681 |
| Tb927.11.2970 | 652.4147 | 725.3955 | 742.2423 | 435.0407 | 479.8140 | 420.8023 | 0.6653 | 5.2763 |
| Tb927.11.300 | 14.7717 | 52.8434 | 97.5209 | 57.6608 | 26.7120 | 31.0428 | 0.5115 | 0.2510 |
| Tb927.11.3010 | 81.2441 | 105.6868 | 43.3426 | 83.1111 | 65.4444 | 90.9726 | -0.0490 | 0.0241 |
| Tb927.11.3020 | 54.1627 | 69.6572 | 70.4318 | 54.0818 | 34.3917 | 36.6477 | 0.6345 | 0.6203 |
| Tb927.11.3030 | 196.9554 | 213.7755 | 189.6239 | 268.4209 | 224.7146 | 217.2995 | -0.2417 | 0.4016 |
| Tb927.11.3080 | 137.8688 | 168.1380 | 208.5863 | 133.6140 | 161.9414 | 143.5729 | 0.2251 | 0.2818 |
| Tb927.11.3100 | 14.7717 | 24.0197 | 51.4694 | 99.0175 | 134.5616 | 141.4172 | -2.0712 | 4.4417 |
| Tb927.11.3110 | 440.6876 | 468.3845 | 514.6936 | 369.4267 | 315.2014 | 350.9560 | 0.4587 | 1.8859 |
| Tb927.11.3120 | 329.9002 | 350.6879 | 425.2994 | 439.8127 | 363.2830 | 379.4119 | -0.0986 | 0.1513 |
| Tb927.11.3140 | 128.0210 | 24.0197 | 92.1031 | 41.7544 | 63.4410 | 19.8329 | 0.9612 | 0.6712 |
| Tb927.11.3180 | 5362.1099 | 5589.3886 | 5309.4704 | 661.3096 | 770.6407 | 842.0357 | 2.8385 | 200.2337 |
| Tb927.11.320 | 54.1627 | 132.1085 | 62.3050 | 128.4444 | 92.1563 | 122.0154 | -0.4574 | 0.4248 |
| Tb927.11.3200 | 66.4724 | 122.5006 | 86.6852 | 80.3274 | 106.8479 | 56.0495 | 0.1802 | 0.1168 |
| Tb927.11.3220 | 659.8005 | 650.9344 | 742.2423 | 437.0290 | 410.6968 | 371.2200 | 0.7506 | 6.1725 |
| Tb927.11.3240 | 196.9554 | 350.6879 | 216.7131 | 189.6841 | 176.2991 | 168.5796 | 0.5182 | 1.0060 |
| Tb927.11.3270 | 36.9291 | 64.8532 | 81.2674 | 53.6842 | 50.0850 | 71.5709 | 0.0590 | 0.0274 |

| | | | | | | | | |
|---|---|---|---|---|---|---|---|---|
| Tb927.11.3300 | 379.1391 | 367.5017 | 314.2340 | 350.7367 | 379.6441 | 350.0937 | -0.0249 | 0.0299 |
| Tb927.11.3330 | 243.7323 | 208.9716 | 249.2200 | 250.1285 | 271.1266 | 298.7868 | -0.2256 | 0.4049 |
| Tb927.11.3340 | 27.0814 | 60.0493 | 56.8872 | 90.2690 | 79.8021 | 104.7694 | -0.9337 | 1.2275 |
| Tb927.11.3370 | 14.7717 | 60.0493 | 8.1267 | 25.0526 | 23.0391 | 15.0902 | 0.4015 | 0.1381 |
| Tb927.11.340 | 36.9291 | 69.6572 | 65.0139 | 394.8770 | 406.6900 | 420.8023 | -2.8348 | 25.5955 |
| Tb927.11.3400 | 157.5643 | 228.1873 | 173.3705 | 575.0173 | 499.8480 | 516.9487 | -1.5068 | 13.2830 |
| Tb927.11.3410 | 36.9291 | 86.4710 | 97.5209 | 104.9824 | 104.5106 | 125.4646 | -0.6040 | 0.6713 |
| Tb927.11.3450 | 704.1154 | 614.9048 | 755.7869 | 529.2863 | 524.8905 | 528.1586 | 0.3894 | 1.9556 |
| Tb927.11.3460 | 251.1181 | 177.7459 | 227.5487 | 294.6665 | 293.8318 | 301.8049 | -0.4411 | 1.1380 |
| Tb927.11.3470 | 876.4514 | 992.0144 | 883.1058 | 782.1985 | 749.9389 | 766.5844 | 0.2603 | 1.2622 |
| Tb927.11.3480 | 204.3412 | 172.9420 | 162.5348 | 165.4268 | 196.6670 | 142.7106 | 0.0967 | 0.0962 |
| Tb927.11.3490 | 103.4016 | 55.2454 | 65.0139 | 48.9123 | 50.4189 | 76.3135 | 0.3510 | 0.2678 |
| Tb927.11.350 | 157.5643 | 146.5203 | 222.1309 | 223.8829 | 251.0926 | 228.9406 | -0.4249 | 0.8341 |
| Tb927.11.3510 | 780.4356 | 778.2389 | 842.4721 | 723.3447 | 702.5252 | 741.1466 | 0.1474 | 0.4887 |
| Tb927.11.3540 | 12.3097 | 40.8335 | 56.8872 | 23.8596 | 45.7443 | 21.1263 | 0.2700 | 0.1045 |
| Tb927.11.3550 | 598.2519 | 756.6211 | 747.6601 | 673.6371 | 739.9220 | 684.2348 | 0.0024 | 0.0036 |
| Tb927.11.3570 | 12.3097 | 31.2256 | 62.3050 | 34.9941 | 20.7018 | 31.4739 | 0.2725 | 0.1078 |
| Tb927.11.360 | 334.8241 | 461.1786 | 300.6894 | 411.1811 | 372.2983 | 463.0549 | -0.1816 | 0.2976 |
| Tb927.11.365 | 9.8478 | 69.6572 | 13.5446 | 39.3684 | 47.0799 | 34.0608 | -0.3647 | 0.1377 |
| Tb927.11.3670 | 19.6955 | 7.2059 | 32.5070 | 3.9766 | 7.6797 | 3.4492 | 1.9589 | 1.1374 |
| Tb927.11.3680 | 27.0814 | 16.8138 | 40.6337 | 5.5672 | 10.6848 | 14.2279 | 1.4669 | 1.0146 |
| Tb927.11.3690 | 66.4724 | 50.4414 | 18.9624 | 14.7134 | 8.6814 | 2.5869 | 2.3874 | 2.2235 |
| Tb927.11.370 | 1351.6062 | 1412.3595 | 1330.0765 | 2265.8703 | 2001.7293 | 2183.3429 | -0.6553 | 11.0063 |
| Tb927.11.3720 | 221.5748 | 213.7755 | 205.8774 | 420.3273 | 434.7375 | 464.3484 | -1.0400 | 7.6462 |
| Tb927.11.3760 | 76.3202 | 67.2552 | 5.4178 | 112.9356 | 151.5905 | 118.5662 | -1.3526 | 1.3955 |
| Tb927.11.3780 | 32.0052 | 28.8237 | 24.3802 | 3.1813 | 1.3356 | 5.1738 | 3.1576 | 3.4006 |
| Tb927.11.3790 | 920.7663 | 929.5631 | 948.1197 | 920.5844 | 978.6603 | 844.1914 | 0.0279 | 0.0555 |
| Tb927.11.3820 | 312.6666 | 398.7273 | 468.6420 | 377.7776 | 390.9967 | 451.4139 | -0.0501 | 0.0610 |
| Tb927.11.3830 | 1688.8923 | 1695.7921 | 1544.0807 | 1797.8237 | 1824.4285 | 1624.5726 | -0.0897 | 0.3147 |
| Tb927.11.3870 | 12.3097 | 4.8039 | 18.9624 | 37.7778 | 52.7562 | 50.8757 | -1.9894 | 2.0475 |
| Tb927.11.3880 | 51.7008 | 14.4118 | 13.5446 | 15.1111 | 23.7069 | 11.2099 | 0.6719 | 0.2893 |
| Tb927.11.3890 | 2284.6823 | 1839.9105 | 1869.1503 | 1396.9818 | 1495.8711 | 1487.4670 | 0.4527 | 4.0013 |
| Tb927.11.390 | 4.9239 | 26.4217 | 13.5446 | 13.5205 | 23.7069 | 6.4672 | 0.0385 | 0.0086 |
| Tb927.11.3900 | 56.6247 | 24.0197 | 32.5070 | 22.2690 | 95.4953 | 56.0495 | -0.6203 | 0.3387 |
| Tb927.11.3910 | 118.1732 | 48.0394 | 43.3426 | 43.7427 | 49.7511 | 58.6364 | 0.4656 | 0.3347 |
| Tb927.11.3920 | 209.2651 | 204.1676 | 260.0557 | 235.4151 | 227.3858 | 266.0195 | -0.1161 | 0.1515 |
| Tb927.11.3930 | 91.0919 | 144.1183 | 151.6992 | 125.2631 | 135.2294 | 150.4713 | -0.0888 | 0.0722 |
| Tb927.11.3940 | 509.6220 | 562.0614 | 495.7312 | 707.0406 | 590.0009 | 634.2214 | -0.2999 | 1.0568 |
| Tb927.11.3950 | 1270.3621 | 1474.8107 | 1527.8272 | 1237.5199 | 1269.8209 | 1255.0772 | 0.1828 | 0.8266 |
| Tb927.11.3960 | 992.1627 | 898.3375 | 958.9554 | 577.0056 | 548.9313 | 557.9079 | 0.7588 | 9.9197 |
| Tb927.11.3970 | 413.6063 | 429.9530 | 487.6044 | 440.2103 | 385.6543 | 360.4413 | 0.1647 | 0.3416 |
| Tb927.11.3980 | 17.2336 | 16.8138 | 67.7228 | 84.7017 | 56.7630 | 88.3857 | -1.1906 | 1.0738 |
| Tb927.11.3990 | 2.4619 | 2.4020 | 2.7089 | 39.3684 | 22.7052 | 18.1083 | -3.4073 | 2.0209 |
| Tb927.11.400 | 347.1338 | 480.3944 | 455.0975 | 395.2747 | 303.1810 | 353.5429 | 0.2862 | 0.6172 |
| Tb927.11.4000 | 135.4068 | 62.4513 | 13.5446 | 71.5789 | 78.1326 | 72.4332 | -0.0662 | 0.0228 |
| Tb927.11.4040 | 315.1286 | 144.1183 | 89.3941 | 188.8888 | 164.6126 | 216.0061 | -0.0506 | 0.0263 |
| Tb927.11.4060 | 224.0367 | 379.5116 | 297.9805 | 236.6081 | 243.4130 | 234.5455 | 0.3360 | 0.6322 |
| Tb927.11.4070 | 147.7165 | 136.9124 | 130.0278 | 159.0643 | 152.2583 | 174.1845 | -0.2260 | 0.3043 |
| Tb927.11.4130 | 997.0866 | 888.7296 | 1135.0347 | 1164.3503 | 1388.6893 | 1154.6193 | -0.2974 | 1.2225 |
| Tb927.11.4150 | 236.3464 | 156.1282 | 75.8496 | 67.6023 | 73.7919 | 79.7627 | 1.0864 | 1.8111 |
| Tb927.11.4160 | 716.4252 | 766.2290 | 929.1573 | 817.1926 | 991.6824 | 663.1085 | -0.0373 | 0.0470 |
| Tb927.11.4170 | 1137.4172 | 1321.0845 | 1384.2548 | 1935.4143 | 1828.1014 | 1996.6550 | -0.5846 | 7.1572 |
| Tb927.11.4230 | 713.9632 | 672.5521 | 828.9275 | 640.2336 | 623.7248 | 602.3163 | 0.2455 | 0.9005 |
| Tb927.11.4240 | 364.3674 | 434.7569 | 495.7312 | 475.6021 | 413.7018 | 516.5175 | -0.1197 | 0.2016 |
| Tb927.11.4260 | 2.4619 | 14.4118 | 83.9763 | 38.1754 | 70.7868 | 67.2594 | -0.8180 | 0.3484 |
| Tb927.11.4270 | 292.9711 | 297.8445 | 327.7785 | 349.9414 | 355.6033 | 402.6940 | -0.2716 | 0.6674 |
| Tb927.11.4320 | 108.3255 | 72.0592 | 56.8872 | 171.7894 | 175.6313 | 194.0174 | -1.1851 | 3.2891 |
| Tb927.11.4330 | 41.8530 | 69.6572 | 40.6337 | 43.3450 | 35.0595 | 43.1150 | 0.3297 | 0.2200 |
| Tb927.11.4350 | 172.3359 | 165.7361 | 159.8259 | 120.0935 | 148.2515 | 103.0448 | 0.4217 | 0.6790 |
| Tb927.11.4360 | 140.3307 | 175.3439 | 143.5724 | 176.5613 | 157.9346 | 134.5188 | -0.0293 | 0.0228 |
| Tb927.11.4370 | 320.0525 | 278.6287 | 192.3329 | 207.5788 | 165.6143 | 167.2861 | 0.5526 | 1.2162 |
| Tb927.11.4390 | 295.4331 | 242.5992 | 441.5529 | 431.0641 | 296.8369 | 312.5836 | -0.0901 | 0.0876 |
| Tb927.11.440 | 736.1207 | 605.2969 | 864.1434 | 730.1049 | 799.0222 | 643.2756 | 0.0195 | 0.0241 |
| Tb927.11.4400 | 17.2336 | 2.4020 | 29.7980 | 73.1696 | 88.4834 | 69.8463 | -2.2515 | 3.0961 |
| Tb927.11.4430 | 22.1575 | 40.8335 | 2.7089 | 7.5556 | 1.6695 | 5.1738 | 2.2047 | 1.1159 |
| Tb927.11.4470 | 150.1785 | 21.6177 | 48.7604 | 5.9649 | 18.0306 | 8.6230 | 2.7519 | 3.2059 |
| Tb927.11.4480 | 9.8478 | 62.4513 | 37.9248 | 30.6199 | 63.4410 | 22.4198 | -0.0807 | 0.0230 |
| Tb927.11.450 | 59.0866 | 48.0394 | 56.8872 | 8.3509 | 0.3339 | 13.7968 | 2.8787 | 2.5388 |
| Tb927.11.4520 | 359.4435 | 336.2761 | 463.2242 | 306.5963 | 268.7893 | 353.9740 | 0.3169 | 0.6839 |
| Tb927.11.4530 | 128.0210 | 307.4524 | 395.5014 | 283.1344 | 249.7570 | 271.6244 | 0.0444 | 0.0274 |

| | | | | | | | | |
|---|---|---|---|---|---|---|---|---|
| Tb927.11.4540 | 83.7060 | 136.9124 | 89.3941 | 112.1403 | 80.4699 | 148.7467 | -0.1348 | 0.0919 |
| Tb927.11.4550 | 64.0105 | 60.0493 | 43.3426 | 254.9005 | 234.3977 | 251.3604 | -2.1388 | 12.2706 |
| Tb927.11.4590 | 630.2572 | 504.4141 | 289.8537 | 365.8478 | 300.8437 | 378.5496 | 0.4494 | 0.8341 |
| Tb927.11.460 | 1381.1495 | 1313.8786 | 1265.0626 | 1089.5901 | 1120.5677 | 1152.8947 | 0.2364 | 1.4207 |
| Tb927.11.4610 | 27.0814 | 14.4118 | 70.4318 | 108.9590 | 120.2039 | 112.0990 | -1.6260 | 2.4910 |
| Tb927.11.4630 | 214.1890 | 218.5794 | 354.8677 | 305.4034 | 320.5438 | 332.4165 | -0.2876 | 0.4813 |
| Tb927.11.4670 | 123.0971 | 84.0690 | 124.6100 | 176.9590 | 164.9465 | 97.4399 | -0.4084 | 0.4470 |
| Tb927.11.470 | 39.3911 | 79.2651 | 73.1407 | 37.7778 | 22.0374 | 49.5822 | 0.8124 | 0.7085 |
| Tb927.11.4700 | 130.4829 | 338.6780 | 154.4081 | 227.0642 | 207.0179 | 222.0422 | -0.0702 | 0.0469 |
| Tb927.11.4710 | 260.9659 | 405.9332 | 438.8440 | 354.3156 | 395.0035 | 416.4908 | -0.0779 | 0.0919 |
| Tb927.11.4720 | 98.4777 | 48.0394 | 67.7228 | 52.8889 | 73.1241 | 62.5167 | 0.1831 | 0.1162 |
| Tb927.11.4740 | 709.0393 | 590.8851 | 503.8579 | 555.5319 | 531.5685 | 438.0483 | 0.2431 | 0.5649 |
| Tb927.11.4760 | 19.6955 | 28.8237 | 2.7089 | 46.9240 | 53.7579 | 36.6477 | -1.4048 | 1.0738 |
| Tb927.11.4780 | 440.6876 | 511.6200 | 666.3927 | 404.0232 | 390.6628 | 418.6465 | 0.4136 | 1.3146 |
| Tb927.11.4790 | 184.6457 | 194.5597 | 184.2061 | 187.2982 | 156.5990 | 208.2454 | 0.0308 | 0.0263 |
| Tb927.11.4800 | 659.8005 | 622.1107 | 474.0599 | 432.2571 | 465.1224 | 426.4072 | 0.4095 | 1.5096 |
| Tb927.11.485 | 273.2756 | 300.2465 | 341.3231 | 287.1110 | 278.8063 | 228.5094 | 0.2013 | 0.3491 |
| Tb927.11.4850 | 613.0236 | 550.0516 | 452.3885 | 477.1928 | 537.2448 | 451.4139 | 0.1415 | 0.2799 |
| Tb927.11.4880 | 2.4619 | 40.8335 | 29.7980 | 36.1871 | 36.0612 | 63.3790 | -0.8915 | 0.4690 |
| Tb927.11.4890 | 2.4619 | 24.0197 | 37.9248 | 67.2046 | 25.0425 | 33.6297 | -0.9753 | 0.4828 |
| Tb927.11.490 | 56.6247 | 105.6868 | 83.9763 | 88.2807 | 141.2396 | 114.6859 | -0.4831 | 0.5179 |
| Tb927.11.4900 | 233.8845 | 242.5992 | 108.3565 | 147.9298 | 120.5378 | 159.0943 | 0.4570 | 0.5840 |
| Tb927.11.4920 | 160.0262 | 163.3341 | 214.0042 | 123.6725 | 177.6347 | 137.1057 | 0.2897 | 0.3802 |
| Tb927.11.4930 | 32.0052 | 62.4513 | 70.4318 | 40.5614 | 67.7817 | 40.0969 | 0.1463 | 0.0716 |
| Tb927.11.4960 | 142.7926 | 141.7163 | 81.2674 | 259.2747 | 212.6942 | 223.7668 | -0.9213 | 2.5521 |
| Tb927.11.4970 | 302.8189 | 273.8248 | 517.4025 | 147.1344 | 127.8836 | 172.4599 | 1.2877 | 5.0546 |
| Tb927.11.4980 | 44.3150 | 88.8730 | 81.2674 | 101.4035 | 93.1580 | 100.0268 | -0.4590 | 0.4861 |
| Tb927.11.4990 | 169.8740 | 55.2454 | 46.0515 | 132.0233 | 105.8462 | 92.6972 | -0.2825 | 0.1708 |
| Tb927.11.500 | 12.3097 | 19.2158 | 24.3802 | 26.2456 | 24.0408 | 47.4265 | -0.8089 | 0.4637 |
| Tb927.11.5000 | 645.0288 | 814.2685 | 609.5055 | 587.7424 | 673.4759 | 595.4179 | 0.1574 | 0.3624 |
| Tb927.11.5030 | 297.8950 | 314.6583 | 279.0181 | 409.1928 | 342.2473 | 385.0168 | -0.3484 | 0.9714 |
| Tb927.11.5040 | 27.0814 | 74.4611 | 54.1783 | 154.2923 | 121.8734 | 170.7353 | -1.5191 | 3.3742 |
| Tb927.11.5050 | 4.9239 | 7.2059 | 10.8357 | 13.9181 | 19.7001 | 12.5033 | -1.0173 | 0.4001 |
| Tb927.11.5060 | 359.4435 | 350.6879 | 354.8677 | 211.1578 | 256.4350 | 264.2949 | 0.5411 | 1.9492 |
| Tb927.11.5080 | 445.6115 | 511.6200 | 414.4638 | 284.7250 | 377.3068 | 336.7280 | 0.4585 | 1.4947 |
| Tb927.11.5090 | 56.6247 | 19.2158 | 78.5585 | 64.4210 | 94.1597 | 60.7921 | -0.5162 | 0.3536 |
| Tb927.11.5130 | 51.7008 | 72.0592 | 121.9011 | 62.4327 | 70.1190 | 97.0087 | 0.0927 | 0.0502 |
| Tb927.11.5140 | 696.7296 | 710.9837 | 612.2144 | 809.2394 | 790.3408 | 763.1352 | -0.2247 | 0.8605 |
| Tb927.11.5150 | 2823.8476 | 2601.3355 | 2375.7171 | 1962.0575 | 2024.7684 | 2211.3676 | 0.3326 | 2.7517 |
| Tb927.11.5170 | 36.9291 | 19.2158 | 62.3050 | 67.6023 | 81.1377 | 82.7808 | -0.9790 | 1.0623 |
| Tb927.11.5180 | 224.0367 | 134.5104 | 102.9387 | 265.6373 | 212.6942 | 188.4125 | -0.5276 | 0.7742 |
| Tb927.11.5190 | 994.6246 | 922.3572 | 861.4345 | 625.5202 | 600.3518 | 662.2462 | 0.5586 | 4.8311 |
| Tb927.11.5240 | 649.9527 | 581.2772 | 728.6977 | 560.7015 | 489.4971 | 579.0343 | 0.2656 | 0.8373 |
| Tb927.11.5260 | 265.8897 | 381.9135 | 276.3092 | 341.1928 | 311.1946 | 311.7213 | -0.0589 | 0.0698 |
| Tb927.11.5270 | 115.7113 | 36.0296 | 97.5209 | 151.1110 | 141.2396 | 96.1464 | -0.6443 | 0.6556 |
| Tb927.11.5280 | 150.1785 | 81.6670 | 154.4081 | 142.3625 | 139.2362 | 174.6157 | -0.2433 | 0.2464 |
| Tb927.11.5340 | 64.0105 | 117.6966 | 140.8635 | 133.6140 | 73.1241 | 116.8416 | -0.0062 | 0.0032 |
| Tb927.11.5360 | 194.4934 | 168.1380 | 86.6852 | 23.4620 | 42.4053 | 33.1985 | 2.1820 | 6.5496 |
| Tb927.11.5370 | 19.6955 | 31.2256 | 16.2535 | 19.8830 | 16.3611 | 45.7019 | -0.2783 | 0.1000 |
| Tb927.11.5380 | 216.6509 | 74.4611 | 86.6852 | 126.0584 | 138.2345 | 124.1712 | -0.0386 | 0.0199 |
| Tb927.11.5390 | 81.2441 | 184.9518 | 105.6476 | 33.0058 | 58.0986 | 56.4806 | 1.3347 | 2.3189 |
| Tb927.11.540 | 51.7008 | 103.2848 | 86.6852 | 53.6842 | 86.8139 | 49.1511 | 0.3474 | 0.2579 |
| Tb927.11.5420 | 68.9344 | 117.6966 | 143.5724 | 139.1812 | 108.1835 | 149.1778 | -0.2669 | 0.2491 |
| Tb927.11.5440 | 541.6273 | 598.0910 | 460.5153 | 507.0173 | 444.4206 | 439.7728 | 0.2040 | 0.4942 |
| Tb927.11.5450 | 12.3097 | 12.0099 | 13.5446 | 48.5146 | 36.3951 | 24.5755 | -1.5345 | 1.2217 |
| Tb927.11.5510 | 49.2388 | 45.6375 | 16.2535 | 66.4093 | 82.4733 | 63.3790 | -0.9237 | 0.9395 |
| Tb927.11.5520 | 49.2388 | 26.4217 | 65.0139 | 63.6257 | 60.7698 | 62.0856 | -0.4148 | 0.3125 |
| Tb927.11.5530 | 44.3150 | 64.8532 | 67.7228 | 77.1462 | 39.7341 | 84.9365 | -0.1896 | 0.1059 |
| Tb927.11.5560 | 17.2336 | 21.6177 | 13.5446 | 65.6140 | 72.4563 | 80.1939 | -2.0506 | 3.5159 |
| Tb927.11.5570 | 135.4068 | 21.6177 | 43.3426 | 48.5146 | 45.0765 | 54.3249 | 0.4396 | 0.2274 |
| Tb927.11.5580 | 356.9816 | 329.0701 | 465.9331 | 289.4969 | 324.8845 | 362.1659 | 0.2358 | 0.4506 |
| Tb927.11.5600 | 228.9606 | 417.9431 | 279.0181 | 263.2513 | 273.7978 | 324.6558 | 0.1057 | 0.1117 |
| Tb927.11.5620 | 98.4777 | 108.0887 | 111.0655 | 136.3976 | 102.1733 | 106.4940 | -0.1198 | 0.1013 |
| Tb927.11.5630 | 196.9554 | 235.3932 | 414.4638 | 213.5438 | 242.0774 | 313.8771 | 0.1349 | 0.1211 |
| Tb927.11.5640 | 736.1207 | 931.9651 | 937.2841 | 693.1225 | 700.8557 | 637.6706 | 0.3579 | 1.6279 |
| Tb927.11.5650 | 12.3097 | 14.4118 | 8.1267 | 608.4208 | 585.6602 | 618.2689 | -5.6854 | 39.4864 |
| Tb927.11.5660 | 204.3412 | 184.9518 | 197.7507 | 146.3391 | 230.3909 | 165.5615 | 0.1127 | 0.1097 |
| Tb927.11.5670 | 182.1837 | 110.4907 | 100.2298 | 81.9181 | 68.7834 | 120.2908 | 0.5396 | 0.6138 |
| Tb927.11.5720 | 73.8583 | 38.4316 | 65.0139 | 58.8538 | 58.7664 | 75.0201 | -0.1217 | 0.0695 |
| Tb927.11.5790 | 347.1338 | 369.9037 | 368.4122 | 240.1870 | 217.3688 | 290.5950 | 0.5380 | 1.7950 |

| | | | | | | | | |
|---|---|---|---|---|---|---|---|---|
| Tb927.11.580 | 73.8583 | 50.4414 | 83.9763 | 124.0701 | 72.7902 | 121.1531 | -0.6133 | 0.6830 |
| Tb927.11.5820 | 19.6955 | 9.6079 | 18.9624 | 13.5205 | 16.0272 | 5.6049 | 0.4492 | 0.1455 |
| Tb927.11.5850 | 7.3858 | 31.2256 | 24.3802 | 216.3274 | 218.7044 | 126.3269 | -3.1572 | 9.9581 |
| Tb927.11.5870 | 36.9291 | 26.4217 | 59.5961 | 191.2748 | 158.9363 | 147.8844 | -2.0313 | 6.5724 |
| Tb927.11.5880 | 98.4777 | 38.4316 | 62.3050 | 70.3859 | 74.7936 | 84.5054 | -0.2056 | 0.1317 |
| Tb927.11.590 | 44.3150 | 4.8039 | 24.3802 | 51.2982 | 79.1343 | 45.7019 | -1.2649 | 0.9645 |
| Tb927.11.600 | 174.7979 | 38.4316 | 81.2674 | 34.9941 | 97.8326 | 53.4626 | 0.6592 | 0.4351 |
| Tb927.11.6010 | 19.6955 | 31.2256 | 43.3426 | 17.0994 | 28.3815 | 11.6410 | 0.7135 | 0.3899 |
| Tb927.11.6030 | 56.6247 | 103.2848 | 181.4972 | 191.2748 | 201.0077 | 153.9205 | -0.6848 | 0.8767 |
| Tb927.11.6040 | 17.2336 | 12.0099 | 27.0891 | 7.9532 | 11.0187 | 9.0541 | 0.9976 | 0.4961 |
| Tb927.11.605 | 273.2756 | 196.9617 | 322.3607 | 305.4034 | 292.8301 | 330.6919 | -0.2323 | 0.3801 |
| Tb927.11.6060 | 110.7874 | 48.0394 | 70.4318 | 18.2924 | 33.3900 | 19.4017 | 1.6850 | 2.5877 |
| Tb927.11.6090 | 371.7533 | 309.8544 | 319.6518 | 461.6840 | 440.7477 | 422.0957 | -0.4034 | 1.4244 |
| Tb927.11.6150 | 2.4619 | 31.2256 | 10.8357 | 46.5263 | 37.3968 | 80.6250 | -1.8749 | 1.5169 |
| Tb927.11.6170 | 29.5433 | 28.8237 | 16.2535 | 2.3860 | 7.0119 | 5.6049 | 2.3133 | 1.9027 |
| Tb927.11.6220 | 329.9002 | 249.8051 | 365.7033 | 298.6431 | 305.1844 | 358.2855 | -0.0275 | 0.0274 |
| Tb927.11.6240 | 228.9606 | 254.6090 | 260.0557 | 111.3450 | 174.6296 | 188.8436 | 0.6468 | 1.4071 |
| Tb927.11.6250 | 9.8478 | 55.2454 | 10.8357 | 33.0058 | 12.3543 | 32.7674 | -0.0306 | 0.0079 |
| Tb927.11.6260 | 61.5486 | 72.0592 | 83.9763 | 68.0000 | 65.1105 | 69.8463 | 0.0981 | 0.0643 |
| Tb927.11.6270 | 723.8110 | 691.7679 | 660.9749 | 558.7132 | 747.9355 | 717.8645 | 0.0368 | 0.0541 |
| Tb927.11.6280 | 280.6614 | 297.8445 | 227.5487 | 357.8946 | 327.5557 | 356.1298 | -0.3666 | 0.9752 |
| Tb927.11.6290 | 41.8530 | 19.2158 | 46.0515 | 34.9941 | 30.3849 | 37.5100 | 0.0528 | 0.0202 |
| Tb927.11.630 | 68.9344 | 74.4611 | 94.8120 | 13.9181 | 12.3543 | 2.5869 | 3.0350 | 5.7314 |
| Tb927.11.6310 | 280.6614 | 269.0209 | 230.2576 | 220.7016 | 304.8505 | 275.5048 | -0.0375 | 0.0366 |
| Tb927.11.6340 | 110.7874 | 146.5203 | 35.2159 | 73.5672 | 105.8462 | 77.1758 | 0.1945 | 0.1080 |
| Tb927.11.6380 | 369.2913 | 295.4425 | 303.3983 | 316.9355 | 378.6424 | 399.2448 | -0.1768 | 0.3128 |
| Tb927.11.6390 | 438.2257 | 324.2662 | 300.6894 | 320.1168 | 305.1844 | 276.3671 | 0.2390 | 0.4506 |
| Tb927.11.640 | 1235.8949 | 1381.1338 | 1118.7813 | 998.9235 | 1165.3103 | 971.8118 | 0.2531 | 1.0146 |
| Tb927.11.6410 | 51.7008 | 50.4414 | 59.5961 | 44.1403 | 45.0765 | 41.8215 | 0.3012 | 0.2235 |
| Tb927.11.6420 | 1612.5721 | 1669.3705 | 1573.8787 | 987.3913 | 1154.2916 | 1033.4662 | 0.6128 | 7.9285 |
| Tb927.11.6440 | 86.1680 | 122.5006 | 94.8120 | 112.5380 | 114.5276 | 98.3022 | -0.0992 | 0.0788 |
| Tb927.11.6460 | 66.4724 | 144.1183 | 92.1031 | 211.1578 | 178.6364 | 178.4960 | -0.9057 | 1.9014 |
| Tb927.11.6480 | 78.7821 | 28.8237 | 67.7228 | 108.1637 | 98.5004 | 81.0562 | -0.7193 | 0.7813 |
| Tb927.11.6490 | 228.9606 | 196.9617 | 276.3092 | 263.6490 | 256.7689 | 261.2768 | -0.1580 | 0.2387 |
| Tb927.11.650 | 66.4724 | 21.6177 | 13.5446 | 48.9123 | 32.0544 | 44.8396 | -0.3008 | 0.1258 |
| Tb927.11.6540 | 600.7139 | 708.5817 | 739.5334 | 359.0875 | 435.7392 | 510.9126 | 0.6497 | 3.1092 |
| Tb927.11.6565 | 51.7008 | 38.4316 | 97.5209 | 37.3801 | 32.7222 | 37.0789 | 0.8010 | 0.7583 |
| Tb927.11.6590 | 88.6299 | 156.1282 | 111.0655 | 180.1403 | 158.6024 | 128.4827 | -0.3914 | 0.4868 |
| Tb927.11.6630 | 4.9239 | 36.0296 | 18.9624 | 10.3392 | 5.6763 | 4.3115 | 1.5618 | 0.7566 |
| Tb927.11.6670 | 135.4068 | 67.2552 | 116.4833 | 82.3158 | 73.7919 | 78.0381 | 0.4448 | 0.4902 |
| Tb927.11.6680 | 137.8688 | 40.8335 | 135.4457 | 139.1812 | 154.9295 | 117.7039 | -0.3953 | 0.3308 |
| Tb927.11.670 | 241.2703 | 232.9913 | 162.5348 | 224.6783 | 149.9210 | 197.4666 | 0.1584 | 0.1709 |
| Tb927.11.6740 | 595.7900 | 441.9628 | 628.4679 | 496.2805 | 526.2261 | 580.7589 | 0.0539 | 0.0768 |
| Tb927.11.6760 | 736.1207 | 1088.0933 | 910.1949 | 923.3680 | 882.1633 | 900.6720 | 0.0154 | 0.0209 |
| Tb927.11.6770 | 260.9659 | 319.4623 | 344.0320 | 356.7016 | 339.9100 | 354.4052 | -0.1866 | 0.3650 |
| Tb927.11.6790 | 462.8451 | 626.9147 | 609.5055 | 1241.0988 | 1277.8345 | 1177.9014 | -1.1222 | 15.4254 |
| Tb927.11.6830 | 36.9291 | 12.0099 | 43.3426 | 116.5146 | 96.4970 | 78.4693 | -1.6708 | 2.6769 |
| Tb927.11.6840 | 96.0157 | 110.4907 | 148.9902 | 188.4911 | 153.5939 | 186.2567 | -0.5755 | 1.0613 |
| Tb927.11.6850 | 34.4672 | 67.2552 | 29.7980 | 120.4912 | 119.8700 | 77.6070 | -1.2665 | 1.9249 |
| Tb927.11.6860 | 17.2336 | 9.6079 | 40.6337 | 0.3977 | 6.0102 | 5.1738 | 2.5313 | 1.3733 |
| Tb927.11.6870 | 489.9265 | 317.0603 | 335.9053 | 331.6490 | 346.9219 | 401.8317 | 0.0822 | 0.0999 |
| Tb927.11.690 | 347.1338 | 331.4721 | 552.6183 | 315.3449 | 361.2796 | 350.0937 | 0.2585 | 0.4460 |
| Tb927.11.6900 | 9.8478 | 14.4118 | 27.0891 | 0.7953 | 1.3356 | 1.2934 | 3.8962 | 2.9941 |
| Tb927.11.6910 | 105.8635 | 50.4414 | 75.8496 | 36.1871 | 44.0748 | 37.9412 | 0.9720 | 1.2892 |
| Tb927.11.6930 | 238.8084 | 208.9716 | 140.8635 | 275.5788 | 239.7401 | 249.2046 | -0.3728 | 0.6679 |
| Tb927.11.6960 | 302.8189 | 297.8445 | 365.7033 | 406.0115 | 353.5999 | 339.3149 | -0.1877 | 0.3595 |
| Tb927.11.6990 | 36.9291 | 69.6572 | 108.3565 | 46.1286 | 53.4240 | 51.7380 | 0.5005 | 0.4019 |
| Tb927.11.700 | 920.7663 | 1035.2499 | 1053.7673 | 1031.9293 | 1055.1234 | 1037.7777 | -0.0548 | 0.1381 |
| Tb927.11.7010 | 760.7401 | 874.3178 | 950.8286 | 510.1986 | 607.6976 | 648.8805 | 0.5487 | 3.0718 |
| Tb927.11.7030 | 22.1575 | 72.0592 | 73.1407 | 33.8012 | 54.0918 | 68.1217 | 0.0992 | 0.0396 |
| Tb927.11.7040 | 125.5590 | 115.2947 | 124.6100 | 104.9824 | 112.5242 | 100.0268 | 0.2015 | 0.2240 |
| Tb927.11.7045 | 125.5590 | 100.8828 | 138.1546 | 164.6315 | 170.6228 | 159.5254 | -0.4440 | 0.7740 |
| Tb927.11.7050 | 7.3858 | 9.6079 | 5.4178 | 5.5672 | 16.6950 | 8.6230 | -0.4602 | 0.1138 |
| Tb927.11.7070 | 135.4068 | 144.1183 | 138.1546 | 130.4327 | 204.3467 | 157.3697 | -0.2376 | 0.2712 |
| Tb927.11.7090 | 54.1627 | 45.6375 | 105.6476 | 34.5965 | 48.0816 | 36.6477 | 0.7752 | 0.7498 |
| Tb927.11.710 | 460.3832 | 451.5707 | 558.0362 | 731.2979 | 848.1055 | 606.1967 | -0.5746 | 2.4932 |
| Tb927.11.7100 | 206.8031 | 257.0110 | 276.3092 | 371.4150 | 320.5438 | 292.3196 | -0.4130 | 0.9996 |
| Tb927.11.7130 | 147.7165 | 110.4907 | 92.1031 | 104.1871 | 91.4885 | 74.1578 | 0.3785 | 0.4300 |
| Tb927.11.7140 | 32.0052 | 86.4710 | 59.5961 | 77.1462 | 45.0765 | 72.8643 | -0.1289 | 0.0636 |
| Tb927.11.715 | 44.3150 | 48.0394 | 32.5070 | 83.9064 | 82.4733 | 80.1939 | -0.9763 | 1.4309 |

| | | | | | | | | |
|---|---|---|---|---|---|---|---|---|
| Tb927.11.7150 | 248.6562 | 254.6090 | 214.0042 | 306.9940 | 273.1300 | 272.9179 | -0.2480 | 0.4862 |
| Tb927.11.7160 | 83.7060 | 62.4513 | 37.9248 | 79.1345 | 65.1105 | 62.0856 | -0.1588 | 0.0968 |
| Tb927.11.7170 | 51.7008 | 28.8237 | 18.9624 | 27.8362 | 26.7120 | 40.0969 | 0.0792 | 0.0275 |
| Tb927.11.7180 | 1799.6797 | 1885.5479 | 1758.0848 | 1558.8297 | 1695.2093 | 1429.6929 | 0.2168 | 1.1508 |
| Tb927.11.720 | 637.6430 | 744.6113 | 796.4206 | 409.1928 | 392.3323 | 395.3644 | 0.8632 | 8.6537 |
| Tb927.11.7200 | 81.2441 | 72.0592 | 108.3565 | 62.0351 | 51.0867 | 42.6838 | 0.7436 | 0.9884 |
| Tb927.11.7210 | 3902.1782 | 3689.4288 | 3862.9106 | 2888.6068 | 2997.4185 | 2929.2321 | 0.3776 | 7.0277 |
| Tb927.11.7211 | 41.8530 | 69.6572 | 70.4318 | 48.1169 | 26.3781 | 19.4017 | 0.9528 | 0.8615 |
| Tb927.11.7212 | 236.3464 | 204.1676 | 232.9666 | 169.0058 | 199.6721 | 210.4011 | 0.2171 | 0.3416 |
| Tb927.11.7216 | 9.8478 | 24.0197 | 32.5070 | 97.0292 | 88.8173 | 88.8169 | -2.0601 | 3.9737 |
| Tb927.11.7230 | 41.8530 | 16.8138 | 21.6713 | 42.5497 | 38.7324 | 56.0495 | -0.7706 | 0.5534 |
| Tb927.11.7240 | 78.7821 | 115.2947 | 108.3565 | 84.7017 | 103.8428 | 78.4693 | 0.1778 | 0.1499 |
| Tb927.11.7250 | 573.6325 | 650.9344 | 636.5947 | 64.4210 | 107.8496 | 99.5956 | 2.7736 | 37.6374 |
| Tb927.11.7260 | 115.7113 | 100.8828 | 116.4833 | 71.1813 | 37.7307 | 52.6003 | 1.0455 | 1.8458 |
| Tb927.11.7270 | 105.8635 | 146.5203 | 162.5348 | 172.9824 | 188.3195 | 185.8256 | -0.4018 | 0.6713 |
| Tb927.11.7280 | 71.3963 | 28.8237 | 29.7980 | 34.9941 | 75.1275 | 46.1330 | -0.2641 | 0.1261 |
| Tb927.11.7290 | 502.2362 | 386.7175 | 452.3885 | 260.4677 | 304.8505 | 306.1164 | 0.6216 | 2.7727 |
| Tb927.11.7310 | 28888.4286 | 37163.3090 | 29611.1332 | 4134.0799 | 4871.5981 | 4603.3870 | 2.8134 | 184.5008 |
| Tb927.11.7320 | 9.8478 | 16.8138 | 21.6713 | 34.9941 | 19.0323 | 17.6771 | -0.5746 | 0.2477 |
| Tb927.11.7330 | 24.6194 | 50.4414 | 48.7604 | 53.2865 | 39.0663 | 63.3790 | -0.3311 | 0.2016 |
| Tb927.11.7360 | 1733.2072 | 1366.7220 | 1568.4609 | 2003.0166 | 1788.3673 | 1743.1389 | -0.2458 | 1.1532 |
| Tb927.11.7370 | 51.7008 | 120.0986 | 162.5348 | 284.7250 | 221.3756 | 295.3376 | -1.2662 | 3.0279 |
| Tb927.11.7380 | 83.7060 | 129.7065 | 102.9387 | 53.2865 | 88.8173 | 74.5889 | 0.5456 | 0.6383 |
| Tb927.11.7390 | 120.6352 | 91.2749 | 54.1783 | 121.6842 | 86.1461 | 76.3135 | -0.0900 | 0.0521 |
| Tb927.11.740 | 103.4016 | 67.2552 | 51.4694 | 80.7251 | 72.4563 | 47.4265 | 0.1494 | 0.0876 |
| Tb927.11.7400 | 824.7506 | 694.1699 | 1029.3871 | 634.6664 | 704.1947 | 637.2395 | 0.3645 | 1.3020 |
| Tb927.11.7410 | 83.7060 | 14.4118 | 18.9624 | 22.6667 | 23.0391 | 21.1263 | 0.8117 | 0.4196 |
| Tb927.11.7420 | 322.5144 | 504.4141 | 327.7785 | 372.6080 | 337.2388 | 289.3016 | 0.2105 | 0.3259 |
| Tb927.11.7450 | 9.8478 | 50.4414 | 35.2159 | 34.5965 | 39.0663 | 29.7493 | -0.1151 | 0.0397 |
| Tb927.11.7460 | 216.6509 | 201.7656 | 135.4457 | 182.1286 | 209.0213 | 178.0649 | -0.0361 | 0.0289 |
| Tb927.11.7470 | 93.5538 | 62.4513 | 130.0278 | 132.4210 | 123.8768 | 131.9319 | -0.4474 | 0.5439 |
| Tb927.11.7475 | 524.3937 | 413.1392 | 251.9290 | 381.7542 | 372.9661 | 464.7795 | -0.0329 | 0.0274 |
| Tb927.11.7490 | 4.9239 | 7.2059 | 10.8357 | 11.1345 | 16.0272 | 13.3656 | -0.8297 | 0.2912 |
| Tb927.11.7500 | 17.2336 | 4.8039 | 13.5446 | 9.9415 | 15.6933 | 13.7968 | -0.1542 | 0.0377 |
| Tb927.11.7510 | 179.7218 | 184.9518 | 222.1309 | 182.5262 | 216.3671 | 162.1123 | 0.0616 | 0.0597 |
| Tb927.11.7530 | 147.7165 | 182.5499 | 127.3189 | 83.9064 | 84.1427 | 66.8282 | 0.9636 | 2.4763 |
| Tb927.11.7550 | 167.4121 | 105.6868 | 211.2953 | 135.2046 | 88.4834 | 132.7942 | 0.4399 | 0.5216 |
| Tb927.11.7560 | 568.7086 | 441.9628 | 463.2242 | 563.4851 | 680.1539 | 599.7294 | -0.3227 | 1.0166 |
| Tb927.11.7570 | 167.4121 | 93.6769 | 151.6992 | 148.3274 | 197.3348 | 150.4713 | -0.2686 | 0.2970 |
| Tb927.11.7580 | 12.3097 | 4.8039 | 21.6713 | 23.8596 | 24.0408 | 17.2460 | -0.7649 | 0.3338 |
| Tb927.11.7590 | 152.6404 | 91.2749 | 59.5961 | 65.2163 | 70.1190 | 89.2480 | 0.4392 | 0.3976 |
| Tb927.11.7600 | 14.7717 | 40.8335 | 18.9624 | 287.1110 | 290.8267 | 115.1170 | -3.2081 | 9.4725 |
| Tb927.11.7660 | 226.4987 | 172.9420 | 219.4220 | 306.9940 | 349.2592 | 364.3216 | -0.7234 | 2.7899 |
| Tb927.11.7695 | 12.3097 | 50.4414 | 10.8357 | 69.1929 | 31.3866 | 61.6544 | -1.1280 | 0.7499 |
| Tb927.11.7700 | 317.5905 | 317.0603 | 498.4401 | 336.0232 | 366.2881 | 316.8951 | 0.1489 | 0.2108 |
| Tb927.11.7707 | 54.1627 | 108.0887 | 54.1783 | 55.2748 | 49.7511 | 49.5822 | 0.4901 | 0.4320 |
| Tb927.11.7740 | 2.4619 | 14.4118 | 2.7089 | 15.1111 | 13.6899 | 11.2099 | -1.0137 | 0.3280 |
| Tb927.11.7780 | 24.6194 | 19.2158 | 8.1267 | 48.1169 | 66.4461 | 73.2955 | -1.8409 | 2.3579 |
| Tb927.11.780 | 440.6876 | 372.3056 | 381.9568 | 412.3741 | 428.3934 | 405.7120 | -0.0608 | 0.0972 |
| Tb927.11.7800 | 113.2493 | 170.5400 | 148.9902 | 282.3390 | 285.4843 | 281.1097 | -0.9718 | 4.0040 |
| Tb927.11.7830 | 371.7533 | 473.1885 | 490.3133 | 669.2628 | 701.8574 | 686.8217 | -0.6255 | 3.9147 |
| Tb927.11.7840 | 51.7008 | 9.6079 | 48.7604 | 114.5263 | 170.2889 | 177.6337 | -2.0801 | 4.2985 |
| Tb927.11.7860 | 1346.6823 | 1371.5259 | 1714.7422 | 1004.8884 | 1156.6289 | 1064.9401 | 0.4567 | 3.0668 |
| Tb927.11.7890 | 780.4356 | 730.1995 | 636.5947 | 892.7481 | 797.0188 | 804.5256 | -0.2146 | 0.7276 |
| Tb927.11.790 | 113.2493 | 45.6375 | 94.8120 | 25.8479 | 35.3934 | 51.3068 | 1.1720 | 1.4325 |
| Tb927.11.7920 | 103.4016 | 48.0394 | 27.0891 | 51.2982 | 45.0765 | 65.1036 | 0.1510 | 0.0691 |
| Tb927.11.7930 | 32.0052 | 105.6868 | 27.0891 | 90.2690 | 80.8038 | 61.2233 | -0.4880 | 0.3086 |
| Tb927.11.7950 | 162.4882 | 245.0011 | 371.1211 | 272.7952 | 220.3739 | 242.7374 | 0.0780 | 0.0640 |
| Tb927.11.7960 | 49.2388 | 16.8138 | 75.8496 | 97.4269 | 43.4070 | 71.5709 | -0.5894 | 0.3729 |
| Tb927.11.7970 | 221.5748 | 105.6868 | 32.5070 | 111.3450 | 119.2022 | 134.5188 | -0.0169 | 0.0070 |
| Tb927.11.800 | 88.6299 | 57.6473 | 59.5961 | 50.5029 | 47.7477 | 37.9412 | 0.5964 | 0.6060 |
| Tb927.11.8020 | 39.3911 | 16.8138 | 24.3802 | 9.9415 | 14.0238 | 21.1263 | 0.8397 | 0.4589 |
| Tb927.11.8030 | 194.4934 | 148.9223 | 151.6992 | 213.9414 | 246.0842 | 261.7080 | -0.5427 | 1.2993 |
| Tb927.11.8040 | 83.7060 | 57.6473 | 48.7604 | 74.3625 | 58.7664 | 72.0020 | -0.1055 | 0.0627 |
| Tb927.11.8060 | 54.1627 | 84.0690 | 81.2674 | 99.0175 | 83.1410 | 97.4399 | -0.3497 | 0.3491 |
| Tb927.11.8080 | 59.0866 | 72.0592 | 124.6100 | 82.7134 | 69.4512 | 78.0381 | 0.1458 | 0.0966 |
| Tb927.11.8100 | 61.5486 | 50.4414 | 2.7089 | 31.4152 | 45.7443 | 33.6297 | 0.0576 | 0.0154 |
| Tb927.11.8150 | 440.6876 | 374.7076 | 268.1824 | 288.7016 | 296.5030 | 307.8410 | 0.2819 | 0.5445 |
| Tb927.11.8165 | 78.7821 | 19.2158 | 35.2159 | 63.6257 | 113.1920 | 105.6317 | -1.0837 | 1.0850 |
| Tb927.11.8170 | 88.6299 | 55.2454 | 97.5209 | 445.7776 | 410.6968 | 447.9647 | -2.4414 | 22.6097 |

| | | | | | | | | |
|---|---|---|---|---|---|---|---|---|
| Tb927.11.8180 | 14.7717 | 19.2158 | 10.8357 | 40.5614 | 23.3730 | 21.5575 | -0.9245 | 0.5165 |
| Tb927.11.8185 | 152.6404 | 100.8828 | 130.0278 | 89.0760 | 88.4834 | 104.3383 | 0.4440 | 0.6228 |
| Tb927.11.820 | 22.1575 | 4.8039 | 10.8357 | 0.7953 | 7.0119 | 3.8803 | 1.6856 | 0.5850 |
| Tb927.11.8210 | 17.2336 | 21.6177 | 8.1267 | 58.0585 | 36.0612 | 37.5100 | -1.4735 | 1.2955 |
| Tb927.11.8220 | 201.8793 | 264.2169 | 257.3468 | 236.6081 | 215.3654 | 223.3356 | 0.0989 | 0.1254 |
| Tb927.11.8240 | 263.4278 | 146.5203 | 303.3983 | 243.3683 | 287.4877 | 218.1618 | -0.0744 | 0.0627 |
| Tb927.11.8250 | 379.1391 | 470.7865 | 316.9429 | 60.4444 | 69.4512 | 77.6070 | 2.4942 | 26.6826 |
| Tb927.11.8260 | 27.0814 | 40.8335 | 35.2159 | 47.7193 | 41.0697 | 44.4084 | -0.3682 | 0.2395 |
| Tb927.11.8270 | 541.6273 | 504.4141 | 449.6796 | 488.7249 | 573.9738 | 527.7274 | -0.0876 | 0.1621 |
| Tb927.11.8290 | 460.3832 | 679.7580 | 517.4025 | 571.0407 | 525.5583 | 513.0683 | 0.0435 | 0.0590 |
| Tb927.11.8300 | 411.1443 | 554.8555 | 471.3509 | 654.5494 | 710.5388 | 635.0837 | -0.4763 | 2.1852 |
| Tb927.11.8320 | 179.7218 | 199.3637 | 97.5209 | 337.2162 | 327.8896 | 282.8343 | -0.9860 | 3.1254 |
| Tb927.11.8330 | 339.7480 | 266.6189 | 300.6894 | 274.7835 | 257.1028 | 272.0556 | 0.1740 | 0.3146 |
| Tb927.11.8340 | 19.6955 | 33.6276 | 10.8357 | 2.7836 | 5.3424 | 3.0180 | 2.5232 | 1.9084 |
| Tb927.11.8400 | 7.3858 | 16.8138 | 83.9763 | 125.6608 | 78.4665 | 87.5234 | -1.4461 | 1.1815 |
| Tb927.11.8410 | 14.7717 | 21.6177 | 13.5446 | 11.1345 | 17.3628 | 11.2099 | 0.3319 | 0.1126 |
| Tb927.11.8430 | 56.6247 | 76.8631 | 43.3426 | 40.9590 | 46.0782 | 67.6905 | 0.1987 | 0.1153 |
| Tb927.11.8460 | 4.9239 | 4.8039 | 18.9624 | 62.8304 | 85.8122 | 98.3022 | -3.1394 | 5.2320 |
| Tb927.11.8470 | 54.1627 | 12.0099 | 24.3802 | 571.4383 | 443.0850 | 496.2535 | -4.0592 | 31.7128 |
| Tb927.11.8500 | 4.9239 | 2.4020 | 10.8357 | 4.3743 | 9.6831 | 7.7607 | -0.2835 | 0.0550 |
| Tb927.11.8700 | 130.4829 | 201.7656 | 195.0418 | 117.7075 | 140.2379 | 143.1418 | 0.3937 | 0.6047 |
| Tb927.11.8720 | 699.1916 | 826.2783 | 774.7493 | 458.9004 | 527.2278 | 539.7996 | 0.5922 | 4.0571 |
| Tb927.11.8740 | 46.7769 | 72.0592 | 94.8120 | 68.0000 | 59.4342 | 83.2119 | 0.0170 | 0.0088 |
| Tb927.11.8760 | 44.3150 | 45.6375 | 48.7604 | 106.1754 | 139.9040 | 57.3429 | -1.1318 | 1.4615 |
| Tb927.11.8775 | 27.0814 | 26.4217 | 21.6713 | 69.5906 | 79.8021 | 50.0134 | -1.4054 | 1.8459 |
| Tb927.11.8780 | 349.5958 | 550.0516 | 587.8342 | 305.0057 | 297.5047 | 318.1886 | 0.6910 | 2.5743 |
| Tb927.11.8790 | 238.8084 | 249.8051 | 154.4081 | 240.5847 | 307.8556 | 371.2200 | -0.5124 | 0.9874 |
| Tb927.11.880 | 4.9239 | 24.0197 | 8.1267 | 92.6549 | 38.3985 | 59.0675 | -2.3447 | 2.5605 |
| Tb927.11.8800 | 24.6194 | 19.2158 | 2.7089 | 41.3567 | 44.0748 | 64.2413 | -1.6665 | 1.4718 |
| Tb927.11.8860 | 140.3307 | 52.8434 | 73.1407 | 44.9357 | 72.1224 | 61.2233 | 0.5788 | 0.5073 |
| Tb927.11.8890 | 41.8530 | 2.4020 | 92.1031 | 280.3507 | 224.7146 | 274.2113 | -2.5187 | 1.2319 |
| Tb927.11.890 | 288.0472 | 297.8445 | 251.9290 | 196.8420 | 266.7859 | 169.4419 | 0.4039 | 0.7555 |
| Tb927.11.8910 | 34.4672 | 9.6079 | 5.4178 | 77.9415 | 93.8258 | 76.7447 | -2.3155 | 3.3979 |
| Tb927.11.8940 | 371.7533 | 453.9727 | 625.7590 | 508.2103 | 479.4801 | 553.1653 | -0.0887 | 0.1176 |
| Tb927.11.8950 | 110.7874 | 158.5301 | 119.1922 | 183.7192 | 108.8513 | 153.9205 | -0.1979 | 0.1837 |
| Tb927.11.8960 | 150.1785 | 168.1380 | 143.5724 | 92.6549 | 65.1105 | 142.7106 | 0.6235 | 0.8347 |
| Tb927.11.8980 | 3237.4539 | 3763.8899 | 4068.7880 | 2583.6011 | 2698.9121 | 2998.6472 | 0.4184 | 3.7547 |
| Tb927.11.8990 | 214.1890 | 74.4611 | 97.5209 | 113.3333 | 96.4970 | 129.3450 | 0.1890 | 0.1258 |
| Tb927.11.900 | 44.3150 | 24.0197 | 5.4178 | 2.7836 | 2.6712 | 10.7787 | 2.1990 | 1.2149 |
| Tb927.11.9000 | 12.3097 | 7.2059 | 5.4178 | 14.3158 | 20.3679 | 12.5033 | -0.9158 | 0.3538 |
| Tb927.11.9010 | 4.9239 | 16.8138 | 5.4178 | 13.5205 | 21.3696 | 13.7968 | -0.8322 | 0.3047 |
| Tb927.11.9040 | 34.4672 | 48.0394 | 37.9248 | 58.8538 | 78.1326 | 36.6477 | -0.5284 | 0.3800 |
| Tb927.11.9050 | 22.1575 | 72.0592 | 18.9624 | 39.3684 | 57.0969 | 19.8329 | -0.0344 | 0.0109 |
| Tb927.11.9070 | 142.7926 | 105.6868 | 100.2298 | 120.8888 | 135.5633 | 105.6317 | -0.0536 | 0.0385 |
| Tb927.11.9090 | 100.9396 | 96.0789 | 189.6239 | 152.3040 | 173.9618 | 159.9566 | -0.3377 | 0.3856 |
| Tb927.11.910 | 123.0971 | 141.7163 | 86.6852 | 135.6023 | 182.3093 | 229.8029 | -0.6353 | 1.0092 |
| Tb927.11.9100 | 1130.0314 | 1025.6420 | 1194.6308 | 1263.7655 | 1401.7114 | 1274.4790 | -0.2353 | 1.1532 |
| Tb927.11.9110 | 236.3464 | 264.2169 | 219.4220 | 214.3391 | 164.9465 | 274.6425 | 0.1414 | 0.1549 |
| Tb927.11.9120 | 7.3858 | 7.2059 | 32.5070 | 5.5672 | 4.0068 | 7.7607 | 1.4329 | 0.6008 |
| Tb927.11.9140 | 39.3911 | 52.8434 | 8.1267 | 73.5672 | 49.4172 | 34.0608 | -0.6355 | 0.3493 |
| Tb927.11.9160 | 342.2100 | 357.8938 | 257.3468 | 273.9882 | 224.0468 | 235.8390 | 0.3867 | 0.9023 |
| Tb927.11.9170 | 758.2782 | 869.5138 | 1075.4386 | 911.0405 | 895.1854 | 908.4327 | -0.0080 | 0.0123 |
| Tb927.11.9180 | 320.0525 | 324.2662 | 327.7785 | 708.2336 | 639.0842 | 727.7810 | -1.0938 | 12.0355 |
| Tb927.11.9190 | 32.0052 | 60.0493 | 73.1407 | 29.4269 | 35.0595 | 34.9231 | 0.7285 | 0.6515 |
| Tb927.11.9210 | 56.6247 | 67.2552 | 37.9248 | 52.0935 | 88.1495 | 85.3677 | -0.4745 | 0.3950 |
| Tb927.11.9250 | 27.0814 | 38.4316 | 56.8872 | 51.2982 | 39.4002 | 86.2300 | -0.5354 | 0.3603 |
| Tb927.11.9270 | 24.6194 | 117.6966 | 70.4318 | 4.3743 | 32.3883 | 53.4626 | 1.2391 | 0.6807 |
| Tb927.11.9280 | 452.9973 | 502.0121 | 620.3412 | 310.9706 | 347.9236 | 319.9132 | 0.6841 | 3.6324 |
| Tb927.11.930 | 452.9973 | 228.1873 | 284.4359 | 194.4560 | 167.6177 | 194.4486 | 0.7958 | 2.0805 |
| Tb927.11.9310 | 61.5486 | 21.6177 | 32.5070 | 43.3450 | 29.0493 | 34.9231 | 0.1097 | 0.0430 |
| Tb927.11.9350 | 199.4173 | 321.8642 | 232.9666 | 249.3332 | 186.6500 | 229.3717 | 0.1832 | 0.2280 |
| Tb927.11.9360 | 317.5905 | 372.3056 | 663.6838 | 388.1168 | 411.0307 | 363.0282 | 0.2166 | 0.2822 |
| Tb927.11.9370 | 224.0367 | 245.0011 | 192.3329 | 184.1169 | 243.4130 | 228.0783 | 0.0143 | 0.0132 |
| Tb927.11.9390 | 155.1024 | 146.5203 | 195.0418 | 157.4736 | 134.2277 | 99.5956 | 0.3408 | 0.4420 |
| Tb927.11.9420 | 265.8897 | 242.5992 | 222.1309 | 381.3565 | 331.2286 | 332.8477 | -0.5153 | 1.7163 |
| Tb927.11.9430 | 88.6299 | 163.3341 | 65.0139 | 138.3859 | 141.5735 | 127.1892 | -0.3551 | 0.3467 |
| Tb927.11.9440 | 1098.0262 | 1208.1919 | 1110.6545 | 1016.8182 | 1176.9968 | 1029.1547 | 0.0843 | 0.2273 |
| Tb927.11.9450 | 54.1627 | 52.8434 | 10.8357 | 25.8479 | 21.0357 | 21.9886 | 0.7837 | 0.4687 |
| Tb927.11.9480 | 305.2808 | 153.7262 | 186.9150 | 228.2572 | 221.7095 | 200.9158 | -0.0106 | 0.0081 |
| Tb927.11.9510 | 654.8766 | 564.4634 | 674.5195 | 362.2688 | 447.7596 | 413.0416 | 0.6293 | 3.6767 |

| | | | | | | | | |
|---|---|---|---|---|---|---|---|---|
| Tb927.11.9520 | 155.1024 | 218.5794 | 216.7131 | 281.9414 | 216.7010 | 190.5682 | -0.2243 | 0.2839 |
| Tb927.11.9530 | 108.3255 | 110.4907 | 94.8120 | 81.1228 | 51.7545 | 53.4626 | 0.7531 | 1.1181 |
| Tb927.11.9540 | 64.0105 | 62.4513 | 67.7228 | 75.1579 | 90.8207 | 65.1036 | -0.2534 | 0.2068 |
| Tb927.11.9550 | 4.9239 | 24.0197 | 46.0515 | 1.1930 | 15.0255 | 11.2099 | 1.4429 | 0.5568 |
| Tb927.11.9560 | 1026.6299 | 1227.4076 | 956.2465 | 890.7598 | 844.0987 | 1005.4415 | 0.2300 | 0.7864 |
| Tb927.11.9570 | 460.3832 | 343.4820 | 384.6657 | 366.2454 | 388.6594 | 377.2561 | 0.0699 | 0.1041 |
| Tb927.11.9590 | 187.1076 | 160.9321 | 165.2437 | 218.7133 | 198.3365 | 160.8189 | -0.1713 | 0.2096 |
| Tb927.11.960 | 563.7847 | 557.2575 | 728.6977 | 318.1285 | 408.3595 | 427.2695 | 0.6793 | 3.1338 |
| Tb927.11.9600 | 56.6247 | 158.5301 | 32.5070 | 64.0234 | 57.0969 | 51.3068 | 0.5283 | 0.3434 |
| Tb927.11.9610 | 91.0919 | 67.2552 | 75.8496 | 71.1813 | 99.5021 | 82.3496 | -0.1128 | 0.0774 |
| Tb927.11.9620 | 76.3202 | 98.4808 | 48.7604 | 679.2044 | 862.1293 | 691.1332 | -3.3085 | 42.6381 |
| Tb927.11.9665 | 12.3097 | 2.4020 | 27.0891 | 36.9824 | 59.4342 | 39.2346 | -1.7224 | 1.3483 |
| Tb927.11.9670 | 140.3307 | 245.0011 | 203.1685 | 401.6372 | 380.9797 | 337.1592 | -0.9279 | 3.6444 |
| Tb927.11.9690 | 162.4882 | 261.8149 | 224.8398 | 307.7893 | 295.1674 | 303.9606 | -0.4821 | 1.1848 |
| Tb927.11.970 | 44.3150 | 64.8532 | 124.6100 | 36.1871 | 49.7511 | 70.7086 | 0.5727 | 0.4411 |
| Tb927.11.9700 | 88.6299 | 103.2848 | 89.3941 | 114.5263 | 92.8241 | 157.3697 | -0.3720 | 0.3994 |
| Tb927.11.9740 | 17.2336 | 19.2158 | 13.5446 | 23.8596 | 37.7307 | 68.5528 | -1.3746 | 1.0433 |
| Tb927.11.9760 | 292.9711 | 199.3637 | 127.3189 | 144.3508 | 149.9210 | 187.1190 | 0.3680 | 0.4464 |
| Tb927.11.9790 | 29.5433 | 105.6868 | 119.1922 | 70.3859 | 89.8190 | 67.2594 | 0.1578 | 0.0816 |
| Tb927.11.9810 | 662.2624 | 504.4141 | 750.3690 | 566.6664 | 666.4640 | 658.7970 | 0.0168 | 0.0205 |
| Tb927.11.9850 | 118.1732 | 269.0209 | 197.7507 | 188.0935 | 173.9618 | 237.9947 | -0.0354 | 0.0230 |
| Tb927.11.9860 | 332.3622 | 285.8347 | 325.0696 | 258.0817 | 224.7146 | 234.9767 | 0.3937 | 1.1009 |
| Tb927.11.9880 | 113.2493 | 153.7262 | 192.3329 | 237.8011 | 287.1538 | 268.6064 | -0.7932 | 2.2971 |
| Tb927.11.9890 | 770.5879 | 665.3462 | 539.0738 | 648.1868 | 639.0842 | 665.6954 | 0.0183 | 0.0241 |
| Tb927.11.9900 | 192.0315 | 228.1873 | 262.7646 | 258.4794 | 232.7282 | 235.4078 | -0.0916 | 0.1114 |
| Tb927.11.9960 | 123.0971 | 40.8335 | 24.3802 | 99.8128 | 118.5344 | 100.4579 | -0.7546 | 0.6190 |
| Tb927.2.100 | 7.3858 | 7.2059 | 5.4178 | 1.5906 | 1.6695 | 3.4492 | 1.5869 | 0.4582 |
| Tb927.2.1045 | 4.9239 | 4.8039 | 5.4178 | 12.3275 | 2.0034 | 13.7968 | -0.8903 | 0.2154 |
| Tb927.2.1080 | 802.5931 | 737.4054 | 1042.9317 | 541.6138 | 587.9975 | 736.4039 | 0.4678 | 1.6694 |
| Tb927.2.1170 | 7.3858 | 14.4118 | 13.5446 | 5.1696 | 6.3441 | 5.1738 | 1.0793 | 0.4153 |
| Tb927.2.1250 | 280.6614 | 170.5400 | 186.9150 | 173.3800 | 184.9805 | 198.7601 | 0.1969 | 0.2434 |
| Tb927.2.1290 | 2.4619 | 7.2059 | 13.5446 | 7.9532 | 10.0170 | 15.0902 | -0.5228 | 0.1361 |
| Tb927.2.1380 | 130.4829 | 139.3144 | 224.8398 | 111.7426 | 128.8853 | 122.8777 | 0.4393 | 0.6416 |
| Tb927.2.160 | 39.3911 | 52.8434 | 43.3426 | 33.0058 | 47.7477 | 26.3001 | 0.3390 | 0.2043 |
| Tb927.2.170 | 41.8530 | 19.2158 | 24.3802 | 7.1579 | 31.0527 | 32.7674 | 0.2679 | 0.0888 |
| Tb927.2.1720 | 260.9659 | 336.2761 | 224.8398 | 363.4618 | 345.9202 | 355.2675 | -0.3695 | 0.9036 |
| Tb927.2.1800 | 29.5433 | 9.6079 | 16.2535 | 18.6900 | 22.7052 | 36.2166 | -0.4848 | 0.2042 |
| Tb927.2.1820 | 56.6247 | 52.8434 | 192.3329 | 14.7134 | 48.0816 | 46.5642 | 1.4590 | 1.3665 |
| Tb927.2.1860 | 4017.8895 | 3768.6939 | 3402.3953 | 3075.9050 | 3089.5748 | 3060.7328 | 0.2789 | 2.7360 |
| Tb927.2.1890 | 352.0577 | 326.6682 | 430.7172 | 339.2045 | 346.9219 | 355.2675 | 0.0886 | 0.1373 |
| Tb927.2.1895 | 120.6352 | 93.6769 | 181.4972 | 223.0876 | 162.9431 | 131.9319 | -0.3933 | 0.4425 |
| Tb927.2.2120 | 59.0866 | 50.4414 | 35.2159 | 107.7660 | 133.2260 | 104.7694 | -1.2512 | 2.5628 |
| Tb927.2.2130 | 667.1863 | 610.1009 | 698.8997 | 825.1458 | 733.5779 | 864.0243 | -0.2945 | 1.1998 |
| Tb927.2.2140 | 236.3464 | 271.4228 | 289.8537 | 169.8011 | 245.0825 | 214.2815 | 0.3405 | 0.6218 |
| Tb927.2.2160 | 502.2362 | 653.3364 | 612.2144 | 563.0874 | 414.3696 | 516.5175 | 0.2433 | 0.5534 |
| Tb927.2.2180 | 433.3018 | 319.4623 | 322.3607 | 492.3039 | 433.4019 | 391.9152 | -0.2927 | 0.6584 |
| Tb927.2.2190 | 51.7008 | 26.4217 | 81.2674 | 90.2690 | 84.8105 | 98.3022 | -0.7882 | 0.8683 |
| Tb927.2.2200 | 83.7060 | 67.2552 | 67.7228 | 30.2222 | 32.7222 | 43.5461 | 1.0406 | 1.5375 |
| Tb927.2.2220 | 98.4777 | 134.5104 | 192.3329 | 144.7485 | 155.9312 | 182.8075 | -0.1892 | 0.1858 |
| Tb927.2.2230 | 93.5538 | 79.2651 | 97.5209 | 125.2631 | 159.9380 | 106.0629 | -0.5366 | 0.7527 |
| Tb927.2.2240 | 76.3202 | 57.6473 | 75.8496 | 38.5731 | 20.0340 | 5.1738 | 1.7154 | 1.6000 |
| Tb927.2.2270 | 339.7480 | 247.4031 | 230.2576 | 192.8654 | 209.6891 | 189.7059 | 0.4660 | 1.1002 |
| Tb927.2.2360 | 157.5643 | 192.1578 | 127.3189 | 104.5847 | 73.7919 | 131.0696 | 0.6290 | 0.9648 |
| Tb927.2.2380 | 189.5695 | 110.4907 | 265.4735 | 69.9883 | 137.9006 | 90.9726 | 0.9153 | 1.3905 |
| Tb927.2.2390 | 147.7165 | 139.3144 | 143.5724 | 31.8129 | 33.0561 | 31.9051 | 2.1531 | 11.3583 |
| Tb927.2.2410 | 91.0919 | 57.6473 | 73.1407 | 50.9006 | 36.0612 | 55.1872 | 0.6440 | 0.6836 |
| Tb927.2.2430 | 59.0866 | 115.2947 | 67.7228 | 87.0877 | 71.1207 | 68.1217 | 0.1008 | 0.0610 |
| Tb927.2.2440 | 627.7952 | 648.5324 | 655.5571 | 503.4384 | 590.3348 | 539.7996 | 0.2413 | 0.8271 |
| Tb927.2.2460 | 118.1732 | 220.9814 | 127.3189 | 200.8186 | 244.4147 | 187.1190 | -0.4361 | 0.6232 |
| Tb927.2.2470 | 233.8845 | 160.9321 | 232.9666 | 68.3976 | 83.8088 | 88.8169 | 1.3794 | 5.6932 |
| Tb927.2.2500 | 248.6562 | 112.8927 | 124.6100 | 186.5028 | 128.2175 | 169.0107 | 0.0093 | 0.0057 |
| Tb927.2.2510 | 110.7874 | 96.0789 | 62.3050 | 128.8420 | 94.4936 | 100.8891 | -0.2633 | 0.2395 |
| Tb927.2.2520 | 81.2441 | 72.0592 | 94.8120 | 136.3976 | 107.8496 | 109.9432 | -0.5165 | 0.7190 |
| Tb927.2.2530 | 164.9501 | 122.5006 | 227.5487 | 170.9941 | 128.5514 | 159.5254 | 0.1621 | 0.1556 |
| Tb927.2.2540 | 73.8583 | 100.8828 | 46.0515 | 57.2631 | 41.0697 | 39.2346 | 0.6882 | 0.6845 |
| Tb927.2.2550 | 81.2441 | 60.0493 | 35.2159 | 83.9064 | 48.0816 | 56.4806 | -0.0886 | 0.0416 |
| Tb927.2.2590 | 211.7270 | 208.9716 | 181.4972 | 260.8654 | 211.6925 | 212.1257 | -0.1834 | 0.2629 |
| Tb927.2.2670 | 137.8688 | 79.2651 | 140.8635 | 139.1812 | 119.8700 | 106.0629 | -0.0321 | 0.0206 |
| Tb927.2.2770 | 7.3858 | 4.8039 | 5.4178 | 5.1696 | 4.3407 | 2.5869 | 0.5397 | 0.1107 |
| Tb927.2.2900 | 27.0814 | 40.8335 | 37.9248 | 57.6608 | 60.4359 | 40.5281 | -0.5857 | 0.4615 |

| | | | | | | | | |
|---|---|---|---|---|---|---|---|---|
| Tb927.2.2910 | 393.9107 | 391.5214 | 360.2855 | 383.7425 | 429.3951 | 394.9333 | -0.0759 | 0.1257 |
| Tb927.2.2940 | 98.4777 | 124.9025 | 116.4833 | 206.7835 | 182.6432 | 194.4486 | -0.7804 | 2.1490 |
| Tb927.2.2950 | 86.1680 | 79.2651 | 92.1031 | 36.1871 | 63.4410 | 35.3543 | 0.9273 | 1.2331 |
| Tb927.2.2970 | 103.4016 | 180.1479 | 186.9150 | 127.2514 | 141.2396 | 143.5729 | 0.1893 | 0.1932 |
| Tb927.2.2990 | 123.0971 | 72.0592 | 18.9624 | 74.3625 | 72.7902 | 92.2661 | -0.1545 | 0.0693 |
| Tb927.2.3000 | 556.3989 | 538.0417 | 620.3412 | 469.2395 | 476.8089 | 455.7254 | 0.2891 | 1.0875 |
| Tb927.2.3055 | 7.3858 | 12.0099 | 8.1267 | 40.5614 | 29.7171 | 34.0608 | -1.9169 | 1.6254 |
| Tb927.2.3265 | 59.0866 | 16.8138 | 59.5961 | 21.8713 | 11.6865 | 14.2279 | 1.5008 | 1.3256 |
| Tb927.2.3285 | 34.4672 | 28.8237 | 51.4694 | 23.8596 | 11.3526 | 12.0722 | 1.2759 | 1.0598 |
| Tb927.2.3305 | 14.7717 | 12.0099 | 21.6713 | 11.5322 | 20.3679 | 11.6410 | 0.1442 | 0.0400 |
| Tb927.2.3315 | 51.7008 | 50.4414 | 62.3050 | 23.0643 | 13.3560 | 14.2279 | 1.6987 | 2.5431 |
| Tb927.2.3340 | 19.6955 | 33.6276 | 62.3050 | 17.0994 | 19.7001 | 9.9164 | 1.2971 | 1.0062 |
| Tb927.2.3370 | 51.7008 | 31.2256 | 56.8872 | 9.9415 | 3.0051 | 4.3115 | 3.0218 | 4.4002 |
| Tb927.2.3390 | 49.2388 | 28.8237 | 13.5446 | 40.5614 | 34.0578 | 25.0067 | -0.1142 | 0.0402 |
| Tb927.2.3400 | 359.4435 | 314.6583 | 311.5250 | 296.2572 | 223.7129 | 283.2655 | 0.2967 | 0.6185 |
| Tb927.2.3420 | 123.0971 | 122.5006 | 48.7604 | 121.2865 | 126.8819 | 105.2006 | -0.2573 | 0.2094 |
| Tb927.2.3440 | 260.9659 | 192.1578 | 338.6142 | 139.5789 | 197.6687 | 193.5863 | 0.5734 | 1.1233 |
| Tb927.2.3610 | 9.8478 | 9.6079 | 10.8357 | 27.8362 | 20.7018 | 5.1738 | -0.8297 | 0.2883 |
| Tb927.2.3620 | 209.2651 | 88.8730 | 102.9387 | 134.0116 | 147.9176 | 146.5909 | -0.0940 | 0.0636 |
| Tb927.2.3720 | 157.5643 | 117.6966 | 151.6992 | 163.0409 | 166.9499 | 183.2387 | -0.2670 | 0.3772 |
| Tb927.2.3730 | 760.7401 | 691.7679 | 679.9373 | 434.2454 | 434.0697 | 432.4433 | 0.7136 | 6.9331 |
| Tb927.2.3750 | 226.4987 | 105.6868 | 181.4972 | 75.5555 | 97.1648 | 143.1418 | 0.7014 | 0.9488 |
| Tb927.2.3780 | 59.0866 | 45.6375 | 51.4694 | 60.4444 | 54.4257 | 70.2774 | -0.2446 | 0.1747 |
| Tb927.2.380 | 128.0210 | 199.3637 | 148.9902 | 111.3450 | 144.5786 | 165.1304 | 0.1799 | 0.1777 |
| Tb927.2.3800 | 68.9344 | 64.8532 | 97.5209 | 51.2982 | 55.7613 | 78.0381 | 0.3187 | 0.2599 |
| Tb927.2.3880 | 4.9239 | 2.4020 | 65.0139 | 161.0526 | 169.2872 | 187.9813 | -2.8495 | 1.2123 |
| Tb927.2.3910 | 317.5905 | 273.8248 | 251.9290 | 174.9707 | 140.2379 | 227.2160 | 0.6393 | 1.5503 |
| Tb927.2.3920 | 88.6299 | 98.4808 | 170.6615 | 55.2748 | 56.4291 | 30.1805 | 1.3280 | 2.3438 |
| Tb927.2.3930 | 27.0814 | 76.8631 | 37.9248 | 56.0701 | 70.4529 | 55.1872 | -0.3529 | 0.2230 |
| Tb927.2.3970 | 686.8818 | 612.5028 | 801.8384 | 652.9588 | 557.9466 | 691.5644 | 0.1422 | 0.3086 |
| Tb927.2.3990 | 17.2336 | 43.2355 | 54.1783 | 17.8947 | 47.7477 | 50.0134 | -0.0171 | 0.0057 |
| Tb927.2.4050 | 4.9239 | 2.4020 | 2.7089 | 2.3860 | 1.6695 | 3.8803 | 0.3461 | 0.0482 |
| Tb927.2.4060 | 258.5039 | 254.6090 | 295.2716 | 251.3215 | 276.4690 | 236.2701 | 0.0789 | 0.1035 |
| Tb927.2.4090 | 280.6614 | 341.0800 | 349.4498 | 271.9999 | 236.7350 | 240.5816 | 0.3735 | 0.9794 |
| Tb927.2.4110 | 120.6352 | 96.0789 | 65.0139 | 3.1813 | 16.0272 | 12.9345 | 3.1285 | 6.4448 |
| Tb927.2.4130 | 39.3911 | 50.4414 | 92.1031 | 74.7602 | 132.2243 | 63.3790 | -0.5800 | 0.4699 |
| Tb927.2.4210 | 962.6194 | 967.9947 | 1088.9832 | 762.7131 | 888.5074 | 907.1393 | 0.2381 | 0.9329 |
| Tb927.2.4240 | 206.8031 | 163.3341 | 216.7131 | 148.7251 | 191.3246 | 165.9927 | 0.2109 | 0.2827 |
| Tb927.2.4330 | 647.4908 | 504.4141 | 465.9331 | 532.0699 | 487.4937 | 499.7027 | 0.0922 | 0.1590 |
| Tb927.2.4340 | 96.0157 | 108.0887 | 113.7744 | 95.8362 | 76.1292 | 108.2186 | 0.1827 | 0.1632 |
| Tb927.2.4380 | 278.1995 | 326.6682 | 308.8161 | 338.4092 | 333.8998 | 302.6672 | -0.0940 | 0.1432 |
| Tb927.2.4400 | 4926.3461 | 4712.6688 | 5417.8269 | 4012.3957 | 4024.1604 | 3907.9423 | 0.3334 | 4.6046 |
| Tb927.2.4410 | 539.1653 | 362.6978 | 541.7827 | 536.0465 | 532.9041 | 595.8491 | -0.2074 | 0.4276 |
| Tb927.2.4440 | 2.4619 | 7.2059 | 8.1267 | 1.9883 | 2.0034 | 2.1557 | 1.5294 | 0.4019 |
| Tb927.2.4445 | 81.2441 | 98.4808 | 35.2159 | 66.0117 | 48.0816 | 59.9298 | 0.3125 | 0.2122 |
| Tb927.2.4460 | 344.6719 | 305.0504 | 406.3370 | 271.9999 | 314.5336 | 276.3671 | 0.2884 | 0.6550 |
| Tb927.2.4470 | 1198.9658 | 1102.5051 | 1313.8230 | 1049.8241 | 1068.4794 | 1129.1815 | 0.1537 | 0.5766 |
| Tb927.2.4530 | 64.0105 | 74.4611 | 94.8120 | 87.4853 | 89.8190 | 54.7560 | 0.0029 | 0.0015 |
| Tb927.2.4550 | 182.1837 | 105.6868 | 154.4081 | 136.3976 | 103.1750 | 113.8236 | 0.3228 | 0.3828 |
| Tb927.2.4560 | 56.6247 | 108.0887 | 92.1031 | 92.6549 | 98.1665 | 60.3610 | 0.0305 | 0.0153 |
| Tb927.2.4580 | 17.2336 | 38.4316 | 37.9248 | 52.4912 | 24.7086 | 68.1217 | -0.6347 | 0.3752 |
| Tb927.2.4620 | 7.3858 | 14.4118 | 46.0515 | 20.2807 | 10.3509 | 21.1263 | 0.3804 | 0.1229 |
| Tb927.2.4650 | 179.7218 | 163.3341 | 143.5724 | 234.2221 | 191.9924 | 185.3944 | -0.3279 | 0.5373 |
| Tb927.2.4670 | 1570.7191 | 1837.5085 | 1668.6907 | 1441.9174 | 1281.5074 | 1201.6146 | 0.3715 | 2.5285 |
| Tb927.2.4680 | 713.9632 | 725.3955 | 696.1908 | 656.1400 | 677.8166 | 691.1332 | 0.0771 | 0.1915 |
| Tb927.2.4710 | 9.8478 | 43.2355 | 27.0891 | 2.3860 | 3.6729 | 9.9164 | 2.3371 | 1.5888 |
| Tb927.2.4780 | 455.4593 | 300.2465 | 390.0835 | 248.1402 | 279.1402 | 303.9606 | 0.4624 | 1.2386 |
| Tb927.2.4795 | 14.7717 | 26.4217 | 10.8357 | 47.3216 | 66.7800 | 81.9185 | -1.9014 | 2.4928 |
| Tb927.2.4830 | 1469.7794 | 1164.9564 | 967.0821 | 784.1868 | 787.6696 | 873.0785 | 0.5603 | 3.0436 |
| Tb927.2.4840 | 54.1627 | 62.4513 | 119.1922 | 68.0000 | 54.7596 | 43.1150 | 0.5006 | 0.4248 |
| Tb927.2.4850 | 667.1863 | 617.3068 | 422.5905 | 441.4033 | 423.3849 | 427.7007 | 0.4039 | 1.2123 |
| Tb927.2.4870 | 236.3464 | 348.2859 | 270.8913 | 406.0115 | 371.2966 | 361.3036 | -0.4109 | 1.0868 |
| Tb927.2.4925 | 541.6273 | 372.3056 | 642.0125 | 553.9413 | 533.5719 | 454.4319 | 0.0103 | 0.0109 |
| Tb927.2.4930 | 32.0052 | 16.8138 | 13.5446 | 64.8187 | 46.4121 | 73.7266 | -1.5607 | 1.8412 |
| Tb927.2.4950 | 886.2992 | 828.6803 | 975.2089 | 821.5669 | 755.2813 | 893.3425 | 0.1224 | 0.3280 |
| Tb927.2.4955 | 2.4619 | 19.2158 | 5.4178 | 33.8012 | 24.0408 | 34.4920 | -1.7528 | 1.1028 |
| Tb927.2.4980 | 46.7769 | 98.4808 | 37.9248 | 64.4210 | 118.2005 | 102.1825 | -0.6306 | 0.5520 |
| Tb927.2.4990 | 88.6299 | 124.9025 | 62.3050 | 54.4795 | 94.4936 | 58.2052 | 0.4153 | 0.3505 |
| Tb927.2.5010 | 928.1522 | 576.4733 | 885.8147 | 845.0288 | 906.5380 | 784.6927 | -0.0869 | 0.1324 |
| Tb927.2.5030 | 487.4645 | 511.6200 | 704.3175 | 289.4969 | 339.9100 | 346.2133 | 0.8017 | 4.1781 |

| | | | | | | | | |
|---|---|---|---|---|---|---|---|---|
| Tb927.2.5060 | 61.5486 | 64.8532 | 127.3189 | 45.3333 | 33.0561 | 52.6003 | 0.9501 | 1.1538 |
| Tb927.2.5070 | 98.4777 | 148.9223 | 35.2159 | 89.8713 | 70.7868 | 115.9793 | 0.0381 | 0.0159 |
| Tb927.2.5120 | 142.7926 | 16.8138 | 65.0139 | 110.5497 | 74.7936 | 134.5188 | -0.5097 | 0.2952 |
| Tb927.2.5130 | 29.5433 | 93.6769 | 54.1783 | 11.5322 | 2.6712 | 9.9164 | 2.8898 | 3.8618 |
| Tb927.2.5150 | 9.8478 | 12.0099 | 8.1267 | 52.4912 | 46.7460 | 53.8937 | -2.3451 | 2.9591 |
| Tb927.2.5180 | 145.2546 | 132.1085 | 37.9248 | 119.6958 | 108.1835 | 109.0809 | -0.0896 | 0.0469 |
| Tb927.2.5190 | 150.1785 | 389.1194 | 270.8913 | 335.6256 | 299.8420 | 362.1659 | -0.2992 | 0.3609 |
| Tb927.2.5210 | 150.1785 | 136.9124 | 159.8259 | 306.5963 | 277.4707 | 283.2655 | -0.9584 | 4.4342 |
| Tb927.2.5230 | 160.0262 | 124.9025 | 146.2813 | 214.3391 | 198.6704 | 229.3717 | -0.5754 | 1.3955 |
| Tb927.2.5250 | 76.3202 | 12.0099 | 29.7980 | 30.6199 | 43.7409 | 40.5281 | 0.0404 | 0.0132 |
| Tb927.2.5260 | 51.7008 | 60.0493 | 46.0515 | 97.0292 | 162.6092 | 158.2320 | -1.4022 | 3.0986 |
| Tb927.2.5280 | 27.0814 | 84.0690 | 48.7604 | 31.8129 | 34.3917 | 31.4739 | 0.7134 | 0.5534 |
| Tb927.2.5440 | 233.8845 | 372.3056 | 292.5627 | 257.2864 | 310.8607 | 316.0328 | 0.0245 | 0.0223 |
| Tb927.2.5480 | 142.7926 | 98.4808 | 54.1783 | 52.8889 | 68.7834 | 87.5234 | 0.5030 | 0.4506 |
| Tb927.2.5500 | 14.7717 | 16.8138 | 2.7089 | 13.5205 | 29.7171 | 28.4559 | -1.0484 | 0.4773 |
| Tb927.2.560 | 29.5433 | 52.8434 | 21.6713 | 8.3509 | 23.3730 | 33.6297 | 0.6770 | 0.3282 |
| Tb927.2.5630 | 17.2336 | 52.8434 | 8.1267 | 15.9064 | 29.0493 | 28.4559 | 0.1013 | 0.0274 |
| Tb927.2.5650 | 81.2441 | 50.4414 | 51.4694 | 108.9590 | 107.5157 | 70.2774 | -0.6460 | 0.7248 |
| Tb927.2.5660 | 194.4934 | 86.4710 | 211.2953 | 101.8011 | 143.9108 | 100.0268 | 0.5054 | 0.5702 |
| Tb927.2.5710 | 59.0866 | 28.8237 | 21.6713 | 70.3859 | 60.7698 | 59.4987 | -0.7929 | 0.7141 |
| Tb927.2.5750 | 401.2966 | 485.1983 | 587.8342 | 477.1928 | 422.7171 | 526.8651 | 0.0458 | 0.0582 |
| Tb927.2.5800 | 105.8635 | 112.8927 | 124.6100 | 219.9063 | 155.5973 | 236.2701 | -0.8336 | 1.9815 |
| Tb927.2.5830 | 179.7218 | 184.9518 | 162.5348 | 122.0818 | 109.1852 | 99.5956 | 0.6731 | 1.6767 |
| Tb927.2.5850 | 59.0866 | 91.2749 | 100.2298 | 122.0818 | 148.9193 | 137.1057 | -0.7071 | 1.2034 |
| Tb927.2.5860 | 878.9133 | 963.1907 | 980.6267 | 1131.7421 | 1111.8863 | 1224.8967 | -0.2975 | 1.7142 |
| Tb927.2.5890 | 246.1942 | 237.7952 | 116.4833 | 274.7835 | 256.4350 | 340.1772 | -0.5320 | 0.9105 |
| Tb927.2.5900 | 9.8478 | 21.6177 | 16.2535 | 0.7953 | 0.3339 | 0.4311 | 4.9489 | 3.5308 |
| Tb927.2.6050 | 147.7165 | 86.4710 | 127.3189 | 40.1637 | 66.7800 | 31.9051 | 1.3755 | 2.5616 |
| Tb927.2.6070 | 497.3123 | 566.8654 | 566.1629 | 400.0466 | 424.0527 | 420.3711 | 0.3891 | 1.7180 |
| Tb927.2.6100 | 7.3858 | 4.8039 | 8.1267 | 0.7953 | 0.3339 | 0.8623 | 3.3669 | 1.1986 |
| Tb927.2.6130 | 738.5826 | 518.8259 | 785.5849 | 268.8186 | 190.6568 | 256.1030 | 1.5134 | 12.0689 |
| Tb927.2.6150 | 19.6955 | 14.4118 | 10.8357 | 18.6900 | 15.3594 | 13.7968 | -0.0857 | 0.0230 |
| Tb927.2.6200 | 7.3858 | 9.6079 | 18.9624 | 28.2339 | 24.3747 | 19.4017 | -1.0158 | 0.5313 |
| Tb927.2.6220 | 86.1680 | 81.6670 | 89.3941 | 36.5848 | 63.1071 | 68.5528 | 0.6118 | 0.6601 |
| Tb927.2.6240 | 24.6194 | 12.0099 | 5.4178 | 17.8947 | 9.0153 | 7.7607 | 0.2865 | 0.0756 |
| Tb927.2.6280 | 4.9239 | 14.4118 | 2.7089 | 9.1462 | 15.6933 | 8.6230 | -0.5889 | 0.1559 |
| Tb927.2.6320 | 137.8688 | 127.3045 | 92.1031 | 91.8596 | 128.8853 | 137.5368 | -0.0008 | 0.0006 |
| Tb927.2.650 | 34.4672 | 21.6177 | 16.2535 | 4.7719 | 7.0119 | 18.1083 | 1.2837 | 0.6781 |
| Tb927.2.690 | 4.9239 | 16.8138 | 5.4178 | 3.1813 | 3.6729 | 1.2934 | 1.7366 | 0.5749 |
| Tb927.2.900 | 34.4672 | 45.6375 | 35.2159 | 23.8596 | 24.0408 | 34.0608 | 0.4965 | 0.3264 |
| Tb927.2.940 | 258.5039 | 206.5696 | 140.8635 | 171.3917 | 162.6092 | 192.7240 | 0.2062 | 0.2428 |
| Tb927.3.1010 | 7.3858 | 2.4020 | 2.7089 | 41.7544 | 44.4087 | 26.3001 | -3.1633 | 2.6554 |
| Tb927.3.1070 | 765.6640 | 715.7876 | 663.6838 | 697.4967 | 733.9118 | 761.8418 | -0.0309 | 0.0571 |
| Tb927.3.1085 | 46.7769 | 12.0099 | 37.9248 | 31.8129 | 42.0714 | 47.4265 | -0.3315 | 0.1587 |
| Tb927.3.1090 | 140.3307 | 264.2169 | 165.2437 | 136.3976 | 169.2872 | 95.2841 | 0.5073 | 0.6535 |
| Tb927.3.1100 | 155.1024 | 168.1380 | 222.1309 | 196.4444 | 151.2566 | 131.5007 | 0.1836 | 0.1982 |
| Tb927.3.1110 | 86.1680 | 86.4710 | 65.0139 | 73.1696 | 105.8462 | 100.4579 | -0.2311 | 0.1954 |
| Tb927.3.1120 | 775.5118 | 744.6113 | 774.7493 | 847.4148 | 977.6586 | 887.7375 | -0.2420 | 1.0114 |
| Tb927.3.1130 | 12.3097 | 62.4513 | 37.9248 | 65.2163 | 116.1971 | 71.1397 | -1.1631 | 1.1173 |
| Tb927.3.1140 | 27.0814 | 31.2256 | 83.9763 | 30.6199 | 34.0578 | 26.7313 | 0.6278 | 0.4044 |
| Tb927.3.1150 | 132.9449 | 129.7065 | 102.9387 | 823.1575 | 706.1981 | 820.9093 | -2.6795 | 44.4162 |
| Tb927.3.1180 | 228.9606 | 132.1085 | 102.9387 | 139.5789 | 161.2736 | 158.2320 | 0.0184 | 0.0123 |
| Tb927.3.1210 | 253.5800 | 257.0110 | 200.4596 | 226.2689 | 226.3841 | 248.7735 | 0.0227 | 0.0221 |
| Tb927.3.1220 | 684.4199 | 648.5324 | 595.9610 | 600.8652 | 639.7520 | 550.5784 | 0.1073 | 0.2436 |
| Tb927.3.1230 | 83.7060 | 60.0493 | 92.1031 | 32.2105 | 13.0221 | 15.9525 | 1.9471 | 3.3305 |
| Tb927.3.1240 | 29.5433 | 45.6375 | 70.4318 | 388.9121 | 372.2983 | 397.5202 | -3.0059 | 24.3853 |
| Tb927.3.1290 | 145.2546 | 93.6769 | 100.2298 | 150.7134 | 120.8717 | 124.1712 | -0.2213 | 0.2242 |
| Tb927.3.1360 | 329.9002 | 254.6090 | 238.3844 | 299.4385 | 215.0315 | 251.7915 | 0.1048 | 0.1204 |
| Tb927.3.1380 | 1250.6666 | 1609.3212 | 1858.3146 | 1214.8532 | 1140.9356 | 1216.2737 | 0.4006 | 1.9446 |
| Tb927.3.1390 | 88.6299 | 36.0296 | 146.2813 | 105.3801 | 81.1377 | 123.7400 | -0.2017 | 0.1148 |
| Tb927.3.1410 | 273.2756 | 194.5597 | 135.4457 | 115.7192 | 195.3314 | 157.3697 | 0.3669 | 0.4248 |
| Tb927.3.1430 | 14.7717 | 16.8138 | 10.8357 | 9.1462 | 7.6797 | 3.8803 | 1.0354 | 0.4259 |
| Tb927.3.1440 | 128.0210 | 220.9814 | 151.6992 | 980.6311 | 1003.0350 | 992.9381 | -2.5676 | 44.8150 |
| Tb927.3.1450 | 22.1575 | 4.8039 | 13.5446 | 14.3158 | 8.6814 | 12.0722 | 0.2071 | 0.0534 |
| Tb927.3.1470 | 12.3097 | 40.8335 | 21.6713 | 1.5906 | 3.3390 | 1.2934 | 3.5702 | 3.3847 |
| Tb927.3.1480 | 174.7979 | 192.1578 | 124.6100 | 309.7776 | 254.7655 | 323.7935 | -0.8486 | 2.8205 |
| Tb927.3.1490 | 56.6247 | 79.2651 | 65.0139 | 55.6725 | 59.1003 | 57.7741 | 0.2206 | 0.1678 |
| Tb927.3.1520 | 4.9239 | 33.6276 | 16.2535 | 1.9883 | 3.3390 | 1.2934 | 3.0384 | 1.9245 |
| Tb927.3.1525 | 22.1575 | 67.2552 | 21.6713 | 28.2339 | 25.3764 | 15.5214 | 0.6893 | 0.3779 |
| Tb927.3.1530 | 24.6194 | 2.4020 | 10.8357 | 9.9415 | 7.0119 | 12.0722 | 0.3848 | 0.0982 |

| | | | | | | | | |
|---|---|---|---|---|---|---|---|---|
| Tb927.3.1550 | 5901.2752 | 5841.5956 | 5807.9105 | 3971.0390 | 3821.1493 | 4023.0593 | 0.5711 | 20.3751 |
| Tb927.3.1570 | 1029.0918 | 1004.0242 | 1067.3119 | 751.9762 | 817.7206 | 761.8418 | 0.4103 | 3.1997 |
| Tb927.3.1590 | 997.0866 | 905.5434 | 864.1434 | 1163.5550 | 1115.8931 | 1003.2857 | -0.2462 | 1.0710 |
| Tb927.3.1600 | 100.9396 | 69.6572 | 97.5209 | 156.6783 | 125.8802 | 153.0582 | -0.7021 | 1.2903 |
| Tb927.3.1610 | 22.1575 | 14.4118 | 27.0891 | 171.3917 | 171.9584 | 176.3403 | -3.0408 | 12.4303 |
| Tb927.3.1620 | 24.6194 | 14.4118 | 18.9624 | 0.7953 | 1.6695 | 3.4492 | 3.3061 | 2.5961 |
| Tb927.3.1660 | 206.8031 | 235.3932 | 165.2437 | 71.1813 | 52.0884 | 91.8349 | 1.5028 | 5.2821 |
| Tb927.3.1690 | 342.2100 | 242.5992 | 146.2813 | 102.9941 | 50.0850 | 69.4151 | 1.7198 | 4.8200 |
| Tb927.3.1720 | 36.9291 | 69.6572 | 62.3050 | 162.6432 | 138.9023 | 154.3516 | -1.4332 | 3.9465 |
| Tb927.3.1740 | 672.1102 | 559.6594 | 417.1727 | 716.9821 | 727.9016 | 641.1198 | -0.3370 | 0.9383 |
| Tb927.3.1780 | 81.2441 | 33.6276 | 35.2159 | 27.4386 | 48.0816 | 33.6297 | 0.4601 | 0.2788 |
| Tb927.3.1790 | 78.7821 | 57.6473 | 29.7980 | 142.7602 | 113.8598 | 123.3089 | -1.1839 | 2.1553 |
| Tb927.3.180 | 4.9239 | 7.2059 | 32.5070 | 17.0994 | 18.3645 | 6.4672 | 0.0717 | 0.0151 |
| Tb927.3.1810 | 118.1732 | 84.0690 | 43.3426 | 60.8421 | 37.7307 | 27.5936 | 0.9645 | 0.9625 |
| Tb927.3.1820 | 100.9396 | 50.4414 | 40.6337 | 672.8418 | 584.9924 | 505.7388 | -3.1917 | 29.0601 |
| Tb927.3.1840 | 485.0026 | 511.6200 | 511.9846 | 474.0115 | 370.9627 | 485.9059 | 0.1816 | 0.3854 |
| Tb927.3.1850 | 189.5695 | 84.0690 | 241.0933 | 174.5730 | 168.9533 | 136.2434 | 0.0968 | 0.0641 |
| Tb927.3.1860 | 2690.9027 | 2353.9324 | 2803.7254 | 2160.4902 | 2121.5993 | 1975.9598 | 0.3259 | 2.7657 |
| Tb927.3.1870 | 4.9239 | 16.8138 | 8.1267 | 9.5439 | 13.0221 | 15.0902 | -0.3277 | 0.0886 |
| Tb927.3.1880 | 297.8950 | 237.7952 | 238.3844 | 295.4618 | 273.4639 | 289.7327 | -0.1484 | 0.2387 |
| Tb927.3.1890 | 206.8031 | 196.9617 | 154.4081 | 233.8244 | 257.4367 | 285.4212 | -0.4733 | 1.1049 |
| Tb927.3.1920 | 371.7533 | 446.7668 | 373.8301 | 331.2513 | 358.2745 | 328.5362 | 0.2289 | 0.5472 |
| Tb927.3.1955 | 19.6955 | 16.8138 | 8.1267 | 9.9415 | 8.6814 | 6.4672 | 0.8369 | 0.3381 |
| Tb927.3.1980 | 721.3490 | 910.3473 | 1007.7158 | 717.3798 | 675.8132 | 651.4674 | 0.3671 | 1.5182 |
| Tb927.3.1990 | 3247.3016 | 3463.6435 | 3180.2644 | 3683.9281 | 3661.2113 | 3663.0491 | -0.1539 | 1.2044 |
| Tb927.3.2000 | 59.0866 | 79.2651 | 29.7980 | 138.7836 | 98.8343 | 116.4105 | -1.0642 | 1.6402 |
| Tb927.3.2020 | 2.4619 | 4.8039 | 18.9624 | 81.5204 | 49.7511 | 65.5348 | -2.9439 | 3.7930 |
| Tb927.3.2030 | 32.0052 | 26.4217 | 32.5070 | 13.5205 | 22.7052 | 15.5214 | 0.8086 | 0.5277 |
| Tb927.3.2040 | 17.2336 | 21.6177 | 24.3802 | 7.9532 | 4.6746 | 18.9706 | 1.0062 | 0.4589 |
| Tb927.3.2060 | 81.2441 | 50.4414 | 113.7744 | 80.7251 | 85.8122 | 75.8824 | 0.0108 | 0.0059 |
| Tb927.3.2070 | 1095.5642 | 1006.4262 | 1219.0111 | 653.7541 | 770.9746 | 922.6607 | 0.5000 | 2.4547 |
| Tb927.3.2080 | 251.1181 | 245.0011 | 151.6992 | 194.4560 | 210.6908 | 160.3877 | 0.1988 | 0.2370 |
| Tb927.3.2100 | 61.5486 | 91.2749 | 73.1407 | 64.4210 | 73.7919 | 88.3857 | -0.0021 | 0.0010 |
| Tb927.3.2130 | 238.8084 | 175.3439 | 232.9666 | 114.9239 | 143.9108 | 157.8008 | 0.6340 | 1.4715 |
| Tb927.3.2150 | 531.7795 | 468.3845 | 506.5668 | 636.2570 | 598.0145 | 551.8718 | -0.2460 | 0.7833 |
| Tb927.3.2170 | 302.8189 | 413.1392 | 379.2479 | 229.0525 | 267.1198 | 216.8684 | 0.6181 | 2.1962 |
| Tb927.3.2220 | 39.3911 | 67.2552 | 29.7980 | 52.8889 | 28.0476 | 42.6838 | 0.1500 | 0.0670 |
| Tb927.3.2230 | 14.7717 | 48.0394 | 56.8872 | 16.7017 | 30.3849 | 20.2640 | 0.8233 | 0.5087 |
| Tb927.3.2250 | 923.2283 | 1008.8282 | 929.1573 | 961.5434 | 1014.3876 | 941.2001 | -0.0276 | 0.0589 |
| Tb927.3.2260 | 56.6247 | 21.6177 | 29.7980 | 44.5380 | 53.7579 | 46.5642 | -0.4225 | 0.2622 |
| Tb927.3.2270 | 14.7717 | 31.2256 | 5.4178 | 77.5438 | 56.4291 | 79.3316 | -2.0319 | 2.6708 |
| Tb927.3.2280 | 568.7086 | 492.4042 | 544.4916 | 344.3741 | 455.4393 | 372.9446 | 0.4519 | 1.6349 |
| Tb927.3.2310 | 132.9449 | 168.1380 | 276.3092 | 149.9181 | 190.3229 | 189.2748 | 0.1202 | 0.1022 |
| Tb927.3.2330 | 593.3280 | 417.9431 | 652.8481 | 402.4326 | 388.9933 | 332.8477 | 0.5634 | 1.9815 |
| Tb927.3.2340 | 221.5748 | 242.5992 | 292.5627 | 182.9239 | 149.2532 | 192.7240 | 0.5268 | 1.2886 |
| Tb927.3.2350 | 14.7717 | 9.6079 | 13.5446 | 18.2924 | 19.7001 | 15.9525 | -0.5120 | 0.2016 |
| Tb927.3.2370 | 64.0105 | 12.0099 | 43.3426 | 52.4912 | 54.4257 | 18.9706 | -0.0809 | 0.0241 |
| Tb927.3.2380 | 194.4934 | 211.3735 | 148.9902 | 291.8829 | 315.8692 | 274.2113 | -0.6651 | 2.1408 |
| Tb927.3.2440 | 41.8530 | 57.6473 | 62.3050 | 24.6550 | 47.0799 | 32.3362 | 0.6323 | 0.5079 |
| Tb927.3.2470 | 7326.7397 | 7808.8106 | 6747.9035 | 546.3857 | 870.8107 | 804.9568 | 3.2995 | 125.1487 |
| Tb927.3.2480 | 83.7060 | 100.8828 | 119.1922 | 86.6900 | 96.8309 | 93.9907 | 0.1274 | 0.1053 |
| Tb927.3.2490 | 428.3779 | 228.1873 | 181.4972 | 332.8419 | 321.5455 | 351.3871 | -0.2607 | 0.3093 |
| Tb927.3.2500 | 238.8084 | 213.7755 | 292.5627 | 322.1051 | 239.0723 | 307.4098 | -0.2231 | 0.3467 |
| Tb927.3.2550 | 34.4672 | 24.0197 | 8.1267 | 27.8362 | 24.3747 | 12.9345 | 0.0393 | 0.0113 |
| Tb927.3.2560 | 22.1575 | 19.2158 | 24.3802 | 23.0643 | 34.7256 | 12.0722 | -0.0934 | 0.0274 |
| Tb927.3.2570 | 39.3911 | 16.8138 | 16.2535 | 30.2222 | 32.3883 | 15.9525 | -0.1152 | 0.0363 |
| Tb927.3.2580 | 14.7717 | 9.6079 | 10.8357 | 27.8362 | 20.7018 | 44.4084 | -1.3973 | 0.9242 |
| Tb927.3.2600 | 4347.7897 | 4599.7762 | 3451.1558 | 510.9939 | 618.7163 | 707.5169 | 2.7553 | 93.8359 |
| Tb927.3.2610 | 332.3622 | 348.2859 | 503.8579 | 273.5905 | 303.8488 | 327.6739 | 0.3852 | 0.9027 |
| Tb927.3.2630 | 29.5433 | 45.6375 | 46.0515 | 52.4912 | 69.4512 | 54.3249 | -0.5431 | 0.4580 |
| Tb927.3.2650 | 566.2467 | 326.6682 | 425.2994 | 592.1167 | 493.1700 | 493.2354 | -0.2602 | 0.4842 |
| Tb927.3.2660 | 263.4278 | 144.1183 | 162.5348 | 547.9763 | 382.3153 | 501.4273 | -1.3270 | 6.0773 |
| Tb927.3.2690 | 2.4619 | 4.8039 | 29.7980 | 27.0409 | 27.3798 | 15.5214 | -0.9408 | 0.3555 |
| Tb927.3.2700 | 182.1837 | 228.1873 | 105.6476 | 157.0759 | 184.3127 | 164.6992 | 0.0327 | 0.0223 |
| Tb927.3.2740 | 509.6220 | 420.3451 | 471.3509 | 362.2688 | 379.3102 | 353.9740 | 0.3543 | 1.2557 |
| Tb927.3.2770 | 869.0656 | 691.7679 | 742.2423 | 572.2336 | 587.9975 | 643.2756 | 0.3531 | 1.5438 |
| Tb927.3.2820 | 187.1076 | 208.9716 | 143.5724 | 169.4034 | 169.9550 | 172.0288 | 0.0813 | 0.0829 |
| Tb927.3.2840 | 64.0105 | 55.2454 | 127.3189 | 48.9123 | 56.0952 | 28.8870 | 0.8728 | 0.8838 |
| Tb927.3.2860 | 307.7428 | 324.2662 | 322.3607 | 451.3448 | 350.9287 | 487.1993 | -0.4334 | 1.2299 |
| Tb927.3.2910 | 44.3150 | 19.2158 | 2.7089 | 41.7544 | 37.0629 | 14.2279 | -0.4824 | 0.1643 |

| | | | | | | | | |
|---|---|---|---|---|---|---|---|---|
| Tb927.3.2950 | 86.1680 | 60.0493 | 59.5961 | 3.5789 | 6.0102 | 5.1738 | 3.7963 | 11.2961 |
| Tb927.3.2980 | 2457.0182 | 2070.4998 | 2668.2798 | 1497.9876 | 1613.4038 | 1634.9202 | 0.5994 | 6.9975 |
| Tb927.3.3020 | 36.9291 | 36.0296 | 37.9248 | 2.3860 | 8.3475 | 6.0361 | 2.7169 | 3.3657 |
| Tb927.3.3040 | 1388.5353 | 1402.7516 | 1600.9679 | 1519.8589 | 1593.3698 | 1509.0245 | -0.0750 | 0.2395 |
| Tb927.3.3050 | 315.1286 | 360.2958 | 157.1170 | 209.1695 | 164.9465 | 167.2861 | 0.6245 | 1.0989 |
| Tb927.3.3090 | 22.1575 | 28.8237 | 18.9624 | 20.6784 | 55.7613 | 18.9706 | -0.4481 | 0.1919 |
| Tb927.3.3100 | 68.9344 | 43.2355 | 35.2159 | 43.3450 | 38.3985 | 85.3677 | -0.1759 | 0.0831 |
| Tb927.3.3120 | 416.0682 | 386.7175 | 346.7409 | 254.1051 | 263.1130 | 273.3490 | 0.5416 | 2.3000 |
| Tb927.3.3140 | 91.0919 | 115.2947 | 54.1783 | 50.9006 | 54.4257 | 52.1691 | 0.7317 | 0.9132 |
| Tb927.3.3160 | 91.0919 | 124.9025 | 186.9150 | 72.7719 | 69.7851 | 63.8102 | 0.9605 | 1.8458 |
| Tb927.3.3170 | 46.7769 | 62.4513 | 119.1922 | 81.5204 | 82.8071 | 38.8035 | 0.1620 | 0.0819 |
| Tb927.3.3180 | 24.6194 | 2.4020 | 2.7089 | 325.6841 | 317.5387 | 353.9740 | -5.0475 | 23.1231 |
| Tb927.3.3260 | 388.9869 | 521.2279 | 357.5766 | 512.1869 | 505.8582 | 515.2241 | -0.2716 | 0.6778 |
| Tb927.3.3270 | 231.4226 | 187.3538 | 257.3468 | 353.9180 | 360.9457 | 455.7254 | -0.7941 | 3.1578 |
| Tb927.3.3280 | 152.6404 | 218.5794 | 173.3705 | 289.8946 | 319.8760 | 290.1639 | -0.7233 | 2.5172 |
| Tb927.3.3290 | 39.3911 | 40.8335 | 18.9624 | 27.8362 | 44.0748 | 40.5281 | -0.1740 | 0.0768 |
| Tb927.3.3300 | 420.9921 | 526.0318 | 428.0083 | 227.0642 | 336.9049 | 274.6425 | 0.7134 | 2.7317 |
| Tb927.3.3330 | 49.2388 | 36.0296 | 78.5585 | 18.2924 | 39.4002 | 37.9412 | 0.7702 | 0.5867 |
| Tb927.3.3340 | 263.4278 | 194.5597 | 116.4833 | 141.9648 | 112.1903 | 127.6204 | 0.5935 | 0.9220 |
| Tb927.3.3360 | 68.9344 | 64.8532 | 89.3941 | 100.2105 | 111.5225 | 129.3450 | -0.6157 | 0.8977 |
| Tb927.3.3370 | 88.6299 | 110.4907 | 73.1407 | 165.0292 | 126.5480 | 176.7714 | -0.7773 | 1.4810 |
| Tb927.3.3390 | 162.4882 | 144.1183 | 138.1546 | 147.5321 | 185.6483 | 172.4599 | -0.1846 | 0.2247 |
| Tb927.3.340 | 78.7821 | 62.4513 | 119.1922 | 9.9415 | 18.0306 | 7.7607 | 2.8516 | 7.0030 |
| Tb927.3.3400 | 135.4068 | 105.6868 | 167.9526 | 165.8245 | 179.9720 | 179.7895 | -0.3664 | 0.5602 |
| Tb927.3.3410 | 226.4987 | 269.0209 | 230.2576 | 209.9648 | 233.3960 | 245.3243 | 0.0770 | 0.0942 |
| Tb927.3.3450 | 54.1627 | 19.2158 | 29.7980 | 61.6374 | 34.0578 | 47.4265 | -0.4707 | 0.2749 |
| Tb927.3.3480 | 403.7585 | 312.2563 | 303.3983 | 404.0232 | 350.2609 | 290.1639 | -0.0344 | 0.0344 |
| Tb927.3.3490 | 19.6955 | 26.4217 | 54.1783 | 37.3801 | 56.4291 | 33.1985 | -0.3524 | 0.1801 |
| Tb927.3.3500 | 273.2756 | 211.3735 | 268.1824 | 70.3859 | 137.5667 | 151.3336 | 1.0664 | 2.5482 |
| Tb927.3.3540 | 288.0472 | 309.8544 | 260.0557 | 342.3858 | 330.8947 | 336.2969 | -0.2328 | 0.5198 |
| Tb927.3.3550 | 17.2336 | 40.8335 | 21.6713 | 1.5906 | 2.3373 | 0.4311 | 4.1655 | 4.3921 |
| Tb927.3.3560 | 179.7218 | 120.0986 | 251.9290 | 192.0701 | 170.2889 | 168.1484 | 0.0517 | 0.0384 |
| Tb927.3.3570 | 98.4777 | 62.4513 | 159.8259 | 56.4678 | 100.8377 | 84.9365 | 0.3987 | 0.3259 |
| Tb927.3.3580 | 147.7165 | 67.2552 | 102.9387 | 36.9824 | 25.0425 | 46.1330 | 1.5583 | 2.9249 |
| Tb927.3.3610 | 83.7060 | 72.0592 | 146.2813 | 152.3040 | 192.6602 | 148.7467 | -0.7171 | 1.1630 |
| Tb927.3.3620 | 61.5486 | 21.6177 | 46.0515 | 37.7778 | 28.7154 | 39.2346 | 0.2882 | 0.1498 |
| Tb927.3.3650 | 44.3150 | 21.6177 | 13.5446 | 0.3977 | 2.3373 | 8.6230 | 2.8217 | 1.6930 |
| Tb927.3.3660 | 342.2100 | 381.9135 | 335.9053 | 409.9881 | 375.9712 | 378.1184 | -0.1338 | 0.2604 |
| Tb927.3.3680 | 115.7113 | 182.5499 | 159.8259 | 145.5438 | 210.6908 | 169.0107 | -0.1982 | 0.2105 |
| Tb927.3.3720 | 123.0971 | 72.0592 | 127.3189 | 95.4386 | 75.7953 | 82.3496 | 0.3437 | 0.3517 |
| Tb927.3.3740 | 59.0866 | 98.4808 | 51.4694 | 53.6842 | 20.3679 | 64.2413 | 0.6021 | 0.4104 |
| Tb927.3.3760 | 123.0971 | 115.2947 | 51.4694 | 128.4444 | 75.4614 | 84.9365 | 0.0109 | 0.0057 |
| Tb927.3.3770 | 295.4331 | 295.4425 | 314.2340 | 199.6256 | 235.0655 | 202.6404 | 0.5045 | 1.6103 |
| Tb927.3.3780 | 27.0814 | 21.6177 | 67.7228 | 25.8479 | 25.7103 | 16.8148 | 0.7566 | 0.4639 |
| Tb927.3.3790 | 295.4331 | 314.6583 | 235.6755 | 202.4093 | 212.0264 | 205.6585 | 0.4503 | 1.2221 |
| Tb927.3.3810 | 467.7690 | 874.3178 | 595.9610 | 450.9472 | 485.8242 | 455.7254 | 0.4778 | 1.2610 |
| Tb927.3.3820 | 327.4383 | 321.8642 | 354.8677 | 112.1403 | 122.2073 | 131.0696 | 1.4579 | 12.3935 |
| Tb927.3.3840 | 17.2336 | 26.4217 | 29.7980 | 5.1696 | 0.6678 | 4.7426 | 2.8096 | 2.1131 |
| Tb927.3.3870 | 61.5486 | 72.0592 | 48.7604 | 63.6257 | 34.0578 | 27.5936 | 0.5445 | 0.3997 |
| Tb927.3.3890 | 1418.0786 | 1220.2017 | 1568.4609 | 1338.9233 | 1319.5720 | 1176.1768 | 0.1321 | 0.3984 |
| Tb927.3.3900 | 430.8399 | 523.6299 | 482.1866 | 683.9763 | 686.4980 | 657.0724 | -0.4969 | 2.8921 |
| Tb927.3.3920 | 51.7008 | 24.0197 | 35.2159 | 75.5555 | 40.7358 | 53.0314 | -0.6097 | 0.4475 |
| Tb927.3.3960 | 9.8478 | 31.2256 | 24.3802 | 115.7192 | 174.2957 | 150.9024 | -2.7525 | 8.0605 |
| Tb927.3.3980 | 384.0630 | 245.0011 | 430.7172 | 391.2981 | 377.6407 | 484.1813 | -0.2441 | 0.3874 |
| Tb927.3.3990 | 44.3150 | 16.8138 | 67.7228 | 60.8421 | 71.7885 | 80.1939 | -0.7344 | 0.6073 |
| Tb927.3.4000 | 4.9239 | 62.4513 | 78.5585 | 77.5438 | 78.4665 | 42.6838 | -0.4501 | 0.2005 |
| Tb927.3.4030 | 3478.7242 | 3612.5657 | 3957.7226 | 2896.5600 | 3166.7057 | 2782.6412 | 0.3201 | 3.1009 |
| Tb927.3.4040 | 78.7821 | 153.7262 | 89.3941 | 33.0058 | 68.1156 | 64.2413 | 0.9626 | 1.2126 |
| Tb927.3.4050 | 19.6955 | 45.6375 | 54.1783 | 39.3684 | 95.4953 | 63.3790 | -0.7358 | 0.5378 |
| Tb927.3.4065 | 2.4619 | 26.4217 | 24.3802 | 27.0409 | 23.3730 | 9.4853 | -0.1740 | 0.0434 |
| Tb927.3.4080 | 233.8845 | 189.7558 | 203.1685 | 207.1812 | 213.6959 | 230.2340 | -0.0545 | 0.0597 |
| Tb927.3.4090 | 4.9239 | 24.0197 | 16.2535 | 25.0526 | 24.3747 | 13.7968 | -0.4846 | 0.1770 |
| Tb927.3.4130 | 103.4016 | 72.0592 | 70.4318 | 56.4678 | 41.0697 | 65.5348 | 0.5962 | 0.6448 |
| Tb927.3.4140 | 7.3858 | 24.0197 | 13.5446 | 7.1579 | 17.0289 | 32.3362 | -0.3253 | 0.0919 |
| Tb927.3.4150 | 1142.3411 | 1397.9476 | 1362.5835 | 1150.0345 | 1214.0597 | 1222.3098 | 0.1217 | 0.3976 |
| Tb927.3.4160 | 246.1942 | 98.4808 | 203.1685 | 240.1870 | 277.8046 | 237.1324 | -0.4655 | 0.6540 |
| Tb927.3.4180 | 128.0210 | 96.0789 | 208.5863 | 347.1577 | 314.5336 | 283.6966 | -1.1351 | 3.7076 |
| Tb927.3.4200 | 2.4619 | 7.2059 | 29.7980 | 0.3977 | 12.3543 | 2.1557 | 1.3855 | 0.3479 |
| Tb927.3.4230 | 152.6404 | 127.3045 | 75.8496 | 130.4327 | 161.9414 | 176.7714 | -0.3938 | 0.4738 |
| Tb927.3.4240 | 29.5433 | 2.4020 | 13.5446 | 3.1813 | 12.3543 | 9.9164 | 0.8346 | 0.2510 |

| | | | | | | | | |
|---|---|---|---|---|---|---|---|---|
| Tb927.3.4250 | 1602.7243 | 1767.8513 | 1676.8174 | 1804.5839 | 1670.8346 | 1620.2611 | -0.0136 | 0.0291 |
| Tb927.3.4270 | 88.6299 | 76.8631 | 65.0139 | 108.9590 | 91.8224 | 64.6725 | -0.2022 | 0.1502 |
| Tb927.3.4290 | 12.3097 | 9.6079 | 5.4178 | 14.3158 | 18.6984 | 11.2099 | -0.6878 | 0.2418 |
| Tb927.3.4300 | 4.9239 | 4.8039 | 8.1267 | 15.1111 | 17.3628 | 12.0722 | -1.3303 | 0.5403 |
| Tb927.3.4310 | 7.3858 | 4.8039 | 5.4178 | 17.0994 | 17.6967 | 14.6591 | -1.4898 | 0.6765 |
| Tb927.3.4320 | 9.8478 | 2.4020 | 13.5446 | 13.1228 | 21.3696 | 14.2279 | -0.9343 | 0.3492 |
| Tb927.3.4330 | 7.3858 | 26.4217 | 5.4178 | 11.1345 | 18.3645 | 15.9525 | -0.2007 | 0.0515 |
| Tb927.3.4340 | 115.7113 | 228.1873 | 127.3189 | 161.8479 | 183.9788 | 180.6518 | -0.1566 | 0.1420 |
| Tb927.3.4370 | 280.6614 | 208.9716 | 230.2576 | 209.5672 | 173.9618 | 223.3356 | 0.2475 | 0.3906 |
| Tb927.3.4380 | 748.4304 | 744.6113 | 682.6462 | 957.1691 | 888.1735 | 787.7108 | -0.2747 | 1.0889 |
| Tb927.3.4390 | 7.3858 | 4.8039 | 5.4178 | 62.4327 | 66.7800 | 37.0789 | -3.2397 | 3.8766 |
| Tb927.3.440 | 9.8478 | 36.0296 | 24.3802 | 7.1579 | 2.3373 | 6.0361 | 2.1865 | 1.4837 |
| Tb927.3.4400 | 71.3963 | 127.3045 | 154.4081 | 262.0584 | 250.7587 | 349.2314 | -1.2914 | 4.1744 |
| Tb927.3.4410 | 76.3202 | 45.6375 | 51.4694 | 46.5263 | 62.4393 | 68.1217 | -0.0292 | 0.0143 |
| Tb927.3.4420 | 273.2756 | 172.9420 | 273.6003 | 161.8479 | 187.6517 | 218.5930 | 0.3397 | 0.5235 |
| Tb927.3.4430 | 588.4042 | 326.6682 | 354.8677 | 357.0992 | 385.3204 | 331.1231 | 0.2429 | 0.3739 |
| Tb927.3.4460 | 228.9606 | 211.3735 | 308.8161 | 218.3157 | 243.4130 | 256.1030 | 0.0580 | 0.0610 |
| Tb927.3.4470 | 32.0052 | 24.0197 | 16.2535 | 4.3743 | 2.3373 | 3.8803 | 2.7824 | 2.6638 |
| Tb927.3.4490 | 17.2336 | 124.9025 | 105.6476 | 42.5497 | 83.8088 | 87.5234 | 0.2112 | 0.0894 |
| Tb927.3.4510 | 270.8136 | 396.3254 | 314.2340 | 15.9064 | 19.3662 | 14.2279 | 4.3024 | 54.0830 |
| Tb927.3.4520 | 630.2572 | 919.9552 | 907.4860 | 923.7656 | 941.2635 | 1042.9515 | -0.2432 | 0.6765 |
| Tb927.3.4530 | 4.9239 | 7.2059 | 5.4178 | 63.6257 | 97.4987 | 82.7808 | -3.7928 | 6.2277 |
| Tb927.3.4550 | 66.4724 | 117.6966 | 138.1546 | 152.7017 | 175.9652 | 209.5388 | -0.7431 | 1.3041 |
| Tb927.3.4560 | 723.8110 | 672.5521 | 679.9373 | 1507.9291 | 1516.5729 | 1591.3741 | -1.1523 | 27.8654 |
| Tb927.3.4570 | 150.1785 | 146.5203 | 102.9387 | 134.4093 | 120.5378 | 139.2614 | 0.0242 | 0.0172 |
| Tb927.3.4590 | 137.8688 | 84.0690 | 46.0515 | 262.0584 | 287.4877 | 280.6786 | -1.6240 | 5.6059 |
| Tb927.3.4600 | 81.2441 | 91.2749 | 35.2159 | 85.4970 | 104.8445 | 86.6611 | -0.4078 | 0.3532 |
| Tb927.3.4620 | 24.6194 | 88.8730 | 81.2674 | 84.3041 | 93.4919 | 101.3202 | -0.5210 | 0.4320 |
| Tb927.3.4640 | 192.0315 | 184.9518 | 211.2953 | 428.6782 | 649.7690 | 462.6238 | -1.3915 | 8.6830 |
| Tb927.3.4680 | 174.7979 | 276.2268 | 238.3844 | 240.5847 | 253.4299 | 207.3831 | -0.0253 | 0.0217 |
| Tb927.3.4700 | 214.1890 | 144.1183 | 83.9763 | 31.0175 | 51.7545 | 44.4084 | 1.7998 | 4.4133 |
| Tb927.3.4710 | 236.3464 | 165.7361 | 154.4081 | 324.8887 | 308.8573 | 384.5857 | -0.8691 | 3.1903 |
| Tb927.3.4720 | 32.0052 | 55.2454 | 43.3426 | 67.2046 | 57.7647 | 50.4445 | -0.4247 | 0.3278 |
| Tb927.3.4730 | 290.5092 | 194.5597 | 197.7507 | 205.5905 | 205.3484 | 167.2861 | 0.2404 | 0.3373 |
| Tb927.3.4740 | 187.1076 | 192.1578 | 165.2437 | 239.7894 | 201.6755 | 225.9225 | -0.2912 | 0.5149 |
| Tb927.3.4750 | 723.8110 | 636.5225 | 647.4303 | 424.7016 | 435.7392 | 507.8945 | 0.5540 | 3.2433 |
| Tb927.3.4760 | 32.0052 | 45.6375 | 65.0139 | 60.0468 | 57.4308 | 62.0856 | -0.3381 | 0.2437 |
| Tb927.3.4770 | 260.9659 | 180.1479 | 157.1170 | 188.0935 | 216.0332 | 177.2026 | 0.0430 | 0.0350 |
| Tb927.3.4780 | 177.2598 | 175.3439 | 162.5348 | 220.7016 | 240.0740 | 213.4192 | -0.3877 | 0.8316 |
| Tb927.3.4790 | 598.2519 | 578.8752 | 614.9234 | 431.4618 | 441.7494 | 532.9012 | 0.3501 | 1.2887 |
| Tb927.3.4800 | 603.1758 | 871.9158 | 658.2660 | 578.5962 | 608.0315 | 588.5195 | 0.2663 | 0.7570 |
| Tb927.3.4820 | 118.1732 | 127.3045 | 100.2298 | 31.8129 | 41.7375 | 33.6297 | 1.6890 | 5.4373 |
| Tb927.3.4860 | 4.9239 | 28.8237 | 10.8357 | 15.5088 | 20.0340 | 23.7132 | -0.4022 | 0.1316 |
| Tb927.3.4870 | 172.3359 | 43.2355 | 51.4694 | 222.6900 | 177.9686 | 203.5027 | -1.1750 | 1.6365 |
| Tb927.3.4920 | 214.1890 | 249.8051 | 224.8398 | 214.7367 | 210.3569 | 204.7962 | 0.1297 | 0.1882 |
| Tb927.3.4930 | 34.4672 | 48.0394 | 94.8120 | 87.4853 | 85.8122 | 107.7875 | -0.6736 | 0.6845 |
| Tb927.3.4940 | 66.4724 | 33.6276 | 27.0891 | 42.9473 | 29.7171 | 28.0247 | 0.3412 | 0.1840 |
| Tb927.3.4970 | 251.1181 | 235.3932 | 208.5863 | 289.8946 | 335.5693 | 343.1953 | -0.4771 | 1.3995 |
| Tb927.3.4990 | 68.9344 | 26.4217 | 48.7604 | 105.3801 | 105.1784 | 96.1464 | -1.0922 | 1.6662 |
| Tb927.3.5000 | 120.6352 | 105.6868 | 189.6239 | 129.6374 | 116.1971 | 130.6384 | 0.1388 | 0.1211 |
| Tb927.3.5020 | 462.8451 | 602.8949 | 457.8064 | 270.8069 | 256.7689 | 245.7554 | 0.9797 | 7.1263 |
| Tb927.3.5030 | 416.0682 | 504.4141 | 360.2855 | 223.4853 | 195.6653 | 218.5930 | 1.0088 | 6.2988 |
| Tb927.3.5040 | 349.5958 | 365.0997 | 284.4359 | 288.7016 | 270.4588 | 281.5409 | 0.2518 | 0.5558 |
| Tb927.3.5060 | 1228.5091 | 1004.0242 | 1370.7102 | 989.3796 | 1018.0605 | 1077.0123 | 0.2229 | 0.7899 |
| Tb927.3.5070 | 32.0052 | 62.4513 | 29.7980 | 69.5906 | 54.4257 | 63.8102 | -0.5886 | 0.4885 |
| Tb927.3.5090 | 76.3202 | 84.0690 | 197.7507 | 152.7017 | 192.9941 | 165.1304 | -0.5202 | 0.5766 |
| Tb927.3.5100 | 450.5354 | 355.4918 | 533.6560 | 332.8419 | 355.2694 | 393.6398 | 0.3062 | 0.7164 |
| Tb927.3.5110 | 12.3097 | 36.0296 | 32.5070 | 9.5439 | 18.6984 | 11.2099 | 1.0297 | 0.5867 |
| Tb927.3.5120 | 356.9816 | 420.3451 | 338.6142 | 321.7074 | 335.9032 | 321.2066 | 0.1907 | 0.4098 |
| Tb927.3.5140 | 17.2336 | 33.6276 | 75.8496 | 203.2046 | 217.3688 | 190.9994 | -2.2882 | 6.9827 |
| Tb927.3.5160 | 2188.6665 | 2389.9620 | 2400.0973 | 1928.2564 | 2028.4413 | 1931.1202 | 0.2448 | 2.0392 |
| Tb927.3.5170 | 305.2808 | 293.0406 | 476.7688 | 247.3449 | 197.3348 | 291.0262 | 0.5453 | 1.1815 |
| Tb927.3.5200 | 238.8084 | 307.4524 | 373.8301 | 238.1987 | 229.3892 | 210.4011 | 0.4377 | 1.0321 |
| Tb927.3.5210 | 288.0472 | 276.2268 | 186.9150 | 159.8596 | 125.2124 | 184.5321 | 0.6818 | 1.5786 |
| Tb927.3.5220 | 278.1995 | 230.5893 | 257.3468 | 245.7543 | 254.4316 | 217.7307 | 0.0926 | 0.1206 |
| Tb927.3.5230 | 777.9737 | 823.8764 | 763.9136 | 762.3154 | 705.5303 | 710.5350 | 0.1198 | 0.3521 |
| Tb927.3.5240 | 19.6955 | 81.6670 | 21.6713 | 70.3859 | 63.4410 | 39.6658 | -0.4887 | 0.2574 |
| Tb927.3.5270 | 49.2388 | 19.2158 | 94.8120 | 19.4854 | 37.0629 | 62.0856 | 0.4550 | 0.2123 |
| Tb927.3.5300 | 14.7717 | 40.8335 | 35.2159 | 34.5965 | 43.4070 | 31.9051 | -0.2777 | 0.1309 |
| Tb927.3.5320 | 645.0288 | 672.5521 | 763.9136 | 821.9645 | 707.8676 | 674.3184 | -0.0839 | 0.1685 |

| | | | | | | | | |
|---|---|---|---|---|---|---|---|---|
| Tb927.3.5340 | 369.2913 | 326.6682 | 398.2103 | 417.1460 | 425.3883 | 456.5877 | -0.2494 | 0.6552 |
| Tb927.3.5350 | 278.1995 | 420.3451 | 214.0042 | 374.5963 | 386.6560 | 523.4159 | -0.4897 | 0.9441 |
| Tb927.3.5360 | 201.8793 | 148.9223 | 81.2674 | 158.2689 | 194.9975 | 196.6043 | -0.3431 | 0.3781 |
| Tb927.3.5370 | 925.6902 | 631.7186 | 899.3593 | 775.4382 | 818.7223 | 826.9454 | 0.0198 | 0.0257 |
| Tb927.3.5380 | 585.9422 | 305.0504 | 552.6183 | 419.9296 | 478.8123 | 449.2581 | 0.0970 | 0.1097 |
| Tb927.3.5400 | 457.9212 | 403.5313 | 446.9707 | 429.0758 | 352.2643 | 360.0101 | 0.1968 | 0.4369 |
| Tb927.3.5430 | 22.1575 | 21.6177 | 2.7089 | 265.2396 | 310.8607 | 307.8410 | -4.2161 | 22.1883 |
| Tb927.3.5440 | 110.7874 | 153.7262 | 148.9902 | 192.0701 | 206.3501 | 147.4532 | -0.4024 | 0.6065 |
| Tb927.3.5450 | 1472.2414 | 1273.0451 | 1216.3021 | 1177.8708 | 1286.8498 | 1039.9334 | 0.1769 | 0.5745 |
| Tb927.3.5460 | 24.6194 | 21.6177 | 18.9624 | 8.3509 | 15.0255 | 5.1738 | 1.1855 | 0.6474 |
| Tb927.3.5470 | 22.1575 | 21.6177 | 21.6713 | 45.3333 | 43.4070 | 50.8757 | -1.0924 | 1.0598 |
| Tb927.3.5490 | 1499.3227 | 1229.8096 | 1273.1893 | 883.9996 | 891.1786 | 936.4575 | 0.5621 | 5.6059 |
| Tb927.3.5510 | 423.4540 | 377.1096 | 365.7033 | 664.0932 | 620.7197 | 723.4695 | -0.7827 | 6.0382 |
| Tb927.3.5520 | 787.8215 | 1068.8775 | 877.6880 | 781.4031 | 717.8846 | 615.2508 | 0.3712 | 1.3787 |
| Tb927.3.5540 | 204.3412 | 194.5597 | 306.1072 | 193.6607 | 176.2991 | 186.6879 | 0.3370 | 0.5656 |
| Tb927.3.5570 | 41.8530 | 81.6670 | 40.6337 | 216.3274 | 277.4707 | 274.2113 | -2.2175 | 10.2999 |
| Tb927.3.5580 | 123.0971 | 170.5400 | 203.1685 | 54.0818 | 69.7851 | 91.8349 | 1.2027 | 2.9591 |
| Tb927.3.5590 | 773.0498 | 607.6989 | 528.2381 | 655.7424 | 710.5388 | 689.4086 | -0.1053 | 0.1985 |
| Tb927.3.5600 | 64.0105 | 79.2651 | 86.6852 | 172.5847 | 152.5922 | 190.5682 | -1.1671 | 3.4588 |
| Tb927.3.5610 | 49.2388 | 7.2059 | 8.1267 | 3.5789 | 0.3339 | 0.8623 | 3.7712 | 2.2158 |
| Tb927.3.5620 | 214.1890 | 199.3637 | 314.2340 | 203.2046 | 196.3331 | 274.2113 | 0.1086 | 0.1083 |
| Tb927.3.5630 | 743.5065 | 713.3856 | 517.4025 | 537.6372 | 592.6721 | 544.9734 | 0.2389 | 0.6170 |
| Tb927.3.5740 | 14.7717 | 50.4414 | 35.2159 | 54.4795 | 45.4104 | 85.3677 | -0.8808 | 0.6986 |
| Tb927.3.5830 | 2193.5904 | 2171.3826 | 1785.1740 | 299.4385 | 333.5659 | 299.2180 | 2.7218 | 122.1945 |
| Tb927.3.585 | 51.7008 | 79.2651 | 29.7980 | 65.6140 | 44.7426 | 48.2888 | 0.0270 | 0.0123 |
| Tb927.3.590 | 39.3911 | 48.0394 | 18.9624 | 39.7661 | 32.0544 | 36.6477 | -0.0186 | 0.0073 |
| Tb927.3.620 | 578.5564 | 502.0121 | 671.8105 | 462.0817 | 463.7868 | 477.2829 | 0.3185 | 1.0959 |
| Tb927.3.630 | 396.3727 | 499.6102 | 547.2005 | 645.8009 | 707.1998 | 594.1245 | -0.4341 | 1.6540 |
| Tb927.3.650 | 71.3963 | 88.8730 | 18.9624 | 53.2865 | 43.0731 | 59.0675 | 0.2145 | 0.1035 |
| Tb927.3.680 | 253.5800 | 401.1293 | 295.2716 | 256.0934 | 203.3450 | 261.7080 | 0.3998 | 0.7991 |
| Tb927.3.700 | 135.4068 | 213.7755 | 138.1546 | 123.2748 | 108.1835 | 117.7039 | 0.4843 | 0.7843 |
| Tb927.3.730 | 3119.2806 | 2598.9336 | 3012.3118 | 1614.8998 | 1529.2611 | 1512.9048 | 0.9062 | 21.7316 |
| Tb927.3.740 | 14.7717 | 7.2059 | 35.2159 | 243.7660 | 296.5030 | 281.9720 | -3.8801 | 19.4203 |
| Tb927.3.760 | 108.3255 | 93.6769 | 186.9150 | 99.0175 | 75.4614 | 91.4038 | 0.5440 | 0.6830 |
| Tb927.3.780 | 83.7060 | 12.0099 | 40.6337 | 95.8362 | 92.8241 | 58.6364 | -0.8603 | 0.6340 |
| Tb927.3.790 | 285.5853 | 187.3538 | 295.2716 | 166.2221 | 285.4843 | 173.3222 | 0.2945 | 0.3496 |
| Tb927.3.800 | 130.4829 | 129.7065 | 73.1407 | 387.3215 | 361.6135 | 396.2267 | -1.7723 | 12.0230 |
| Tb927.3.830 | 297.8950 | 247.4031 | 270.8913 | 180.9356 | 167.9516 | 146.5909 | 0.7193 | 2.6064 |
| Tb927.3.870 | 12.3097 | 45.6375 | 56.8872 | 356.3039 | 369.6271 | 392.7775 | -3.2965 | 21.8306 |
| Tb927.3.880 | 14.7717 | 12.0099 | 16.2535 | 4.7719 | 16.6950 | 6.0361 | 0.6367 | 0.2066 |
| Tb927.3.890 | 376.6771 | 293.0406 | 379.2479 | 235.0174 | 311.1946 | 291.0262 | 0.3234 | 0.6891 |
| Tb927.3.910 | 551.4750 | 610.1009 | 549.9094 | 779.4148 | 904.2007 | 889.8933 | -0.5878 | 4.3431 |
| Tb927.3.920 | 76.3202 | 100.8828 | 100.2298 | 53.2865 | 87.1478 | 80.6250 | 0.3261 | 0.2960 |
| Tb927.3.930 | 9.8478 | 4.8039 | 8.1267 | 0.3977 | 2.3373 | 0.8623 | 2.6393 | 0.8907 |
| Tb927.3.940 | 41.8530 | 24.0197 | 29.7980 | 48.5146 | 30.3849 | 64.6725 | -0.5833 | 0.3803 |
| Tb927.3.960 | 91.0919 | 38.4316 | 73.1407 | 305.0057 | 253.0960 | 325.9493 | -2.1287 | 10.6552 |
| Tb927.3.980 | 123.0971 | 110.4907 | 102.9387 | 45.7310 | 46.0782 | 45.2707 | 1.2967 | 3.6712 |
| Tb927.4.1030 | 327.4383 | 281.0307 | 292.5627 | 274.3858 | 274.7995 | 312.5836 | 0.0649 | 0.0869 |
| Tb927.4.1080 | 401.2966 | 362.6978 | 428.0083 | 432.2571 | 344.9185 | 438.4794 | -0.0288 | 0.0332 |
| Tb927.4.1100 | 86.1680 | 74.4611 | 73.1407 | 30.2222 | 33.7239 | 16.8148 | 1.5297 | 2.6558 |
| Tb927.4.1130 | 24.6194 | 81.6670 | 21.6713 | 19.0877 | 31.0527 | 37.5100 | 0.5530 | 0.2799 |
| Tb927.4.1150 | 36.9291 | 19.2158 | 18.9624 | 30.2222 | 34.7256 | 36.2166 | -0.4263 | 0.2280 |
| Tb927.4.1170 | 1595.3385 | 1897.5578 | 1991.0514 | 270.4092 | 347.2558 | 365.6151 | 2.4792 | 68.4566 |
| Tb927.4.1190 | 401.2966 | 297.8445 | 341.3231 | 161.0526 | 151.5905 | 234.9767 | 0.9273 | 3.2854 |
| Tb927.4.120 | 32.0052 | 72.0592 | 86.6852 | 99.4152 | 71.4546 | 87.9546 | -0.4442 | 0.3703 |
| Tb927.4.1210 | 132.9449 | 69.6572 | 132.7368 | 106.9707 | 79.4682 | 107.3563 | 0.1885 | 0.1485 |
| Tb927.4.1220 | 150.1785 | 117.6966 | 151.6992 | 79.5321 | 75.7953 | 75.8824 | 0.8580 | 2.1150 |
| Tb927.4.1250 | 93.5538 | 112.8927 | 127.3189 | 84.7017 | 125.5463 | 88.8169 | 0.1548 | 0.1257 |
| Tb927.4.1260 | 81.2441 | 72.0592 | 62.3050 | 36.1871 | 91.4885 | 40.9592 | 0.3527 | 0.2240 |
| Tb927.4.1280 | 51.7008 | 28.8237 | 29.7980 | 56.0701 | 68.4495 | 66.8282 | -0.7921 | 0.7996 |
| Tb927.4.1300 | 128.0210 | 204.1676 | 181.4972 | 203.2046 | 226.3841 | 215.5749 | -0.3292 | 0.5321 |
| Tb927.4.1310 | 214.1890 | 254.6090 | 262.7646 | 217.5204 | 207.0179 | 203.9339 | 0.2181 | 0.3828 |
| Tb927.4.1350 | 17.2336 | 43.2355 | 5.4178 | 74.3625 | 53.0901 | 91.8349 | -1.7166 | 1.7935 |
| Tb927.4.1360 | 19.6955 | 21.6177 | 37.9248 | 21.0760 | 19.0323 | 26.7313 | 0.2396 | 0.0982 |
| Tb927.4.140 | 64.0105 | 74.4611 | 40.6337 | 35.7895 | 51.0867 | 49.5822 | 0.3971 | 0.3015 |
| Tb927.4.1400 | 231.4226 | 278.6287 | 162.5348 | 144.7485 | 219.3722 | 230.2340 | 0.1814 | 0.1874 |
| Tb927.4.1430 | 470.2309 | 547.6496 | 642.0125 | 493.4968 | 607.3637 | 527.2963 | 0.0256 | 0.0309 |
| Tb927.4.1450 | 221.5748 | 220.9814 | 200.4596 | 180.5379 | 178.6364 | 137.1057 | 0.3737 | 0.6929 |
| Tb927.4.1470 | 6664.4773 | 7083.4151 | 6268.4258 | 7838.2886 | 7383.1923 | 7826.2321 | -0.2030 | 1.9896 |
| Tb927.4.1520 | 142.7926 | 110.4907 | 92.1031 | 48.5146 | 91.8224 | 38.3723 | 0.9487 | 1.2217 |

| | | | | | | | | |
|---|---|---|---|---|---|---|---|---|
| Tb927.4.1600 | 49.2388 | 96.0789 | 29.7980 | 63.2280 | 88.1495 | 76.7447 | -0.3738 | 0.2544 |
| Tb927.4.1630 | 509.6220 | 453.9727 | 571.5807 | 393.2864 | 420.0459 | 374.2381 | 0.3680 | 1.3256 |
| Tb927.4.1640 | 300.3569 | 569.2673 | 243.8022 | 250.9239 | 277.4707 | 289.3016 | 0.4481 | 0.6829 |
| Tb927.4.1660 | 142.7926 | 192.1578 | 143.5724 | 80.3274 | 110.8547 | 105.6317 | 0.6903 | 1.3708 |
| Tb927.4.1680 | 371.7533 | 473.1885 | 446.9707 | 370.6197 | 424.0527 | 405.2809 | 0.1061 | 0.1875 |
| Tb927.4.1690 | 44.3150 | 38.4316 | 5.4178 | 101.4035 | 116.5310 | 104.3383 | -1.8536 | 2.9716 |
| Tb927.4.170 | 9.8478 | 98.4808 | 18.9624 | 111.3450 | 131.8904 | 92.2661 | -1.3900 | 1.1863 |
| Tb927.4.1700 | 108.3255 | 117.6966 | 130.0278 | 149.9181 | 124.2107 | 127.6204 | -0.1756 | 0.1881 |
| Tb927.4.1710 | 78.7821 | 110.4907 | 102.9387 | 66.0117 | 56.4291 | 85.3677 | 0.4934 | 0.5647 |
| Tb927.4.1720 | 521.9317 | 391.5214 | 381.9568 | 351.1343 | 347.9236 | 326.3804 | 0.3381 | 0.9257 |
| Tb927.4.1730 | 2.4619 | 9.6079 | 29.7980 | 74.7602 | 43.4070 | 60.7921 | -2.1206 | 2.1020 |
| Tb927.4.1740 | 125.5590 | 204.1676 | 154.4081 | 269.2162 | 233.0621 | 247.9112 | -0.6299 | 1.5569 |
| Tb927.4.1770 | 66.4724 | 38.4316 | 21.6713 | 25.0526 | 56.4291 | 47.4265 | -0.0219 | 0.0081 |
| Tb927.4.180 | 125.5590 | 110.4907 | 124.6100 | 149.9181 | 88.4834 | 134.5188 | -0.0475 | 0.0299 |
| Tb927.4.1810 | 194.4934 | 240.1972 | 279.0181 | 123.6725 | 118.8683 | 183.6698 | 0.7437 | 1.7210 |
| Tb927.4.1840 | 73.8583 | 117.6966 | 113.7744 | 117.3099 | 133.8938 | 121.1531 | -0.2881 | 0.3204 |
| Tb927.4.1850 | 137.8688 | 40.8335 | 121.9011 | 127.6491 | 112.5242 | 128.9138 | -0.2995 | 0.2278 |
| Tb927.4.1870 | 209.2651 | 211.3735 | 287.1448 | 217.1227 | 226.0502 | 274.2113 | -0.0221 | 0.0198 |
| Tb927.4.1880 | 36.9291 | 52.8434 | 56.8872 | 131.2280 | 103.1750 | 84.5054 | -1.1237 | 1.8920 |
| Tb927.4.1890 | 1152.1889 | 1503.6344 | 1511.5737 | 1580.3033 | 1633.4378 | 1410.7223 | -0.1509 | 0.4464 |
| Tb927.4.1910 | 14.7717 | 43.2355 | 5.4178 | 50.5029 | 34.7256 | 30.1805 | -0.8494 | 0.4447 |
| Tb927.4.1980 | 494.8504 | 465.9825 | 701.6086 | 468.8419 | 512.2023 | 477.7140 | 0.1854 | 0.3658 |
| Tb927.4.1990 | 1693.8162 | 2536.4823 | 1836.6433 | 492.7015 | 653.7758 | 535.0570 | 1.8511 | 29.1889 |
| Tb927.4.2000 | 22.1575 | 2.4020 | 2.7089 | 14.3158 | 21.0357 | 17.2460 | -0.9399 | 0.3204 |
| Tb927.4.2030 | 12.3097 | 26.4217 | 10.8357 | 109.3567 | 200.3399 | 139.6926 | -3.1672 | 8.7837 |
| Tb927.4.2080 | 96.0157 | 76.8631 | 51.4694 | 52.8889 | 51.4206 | 59.0675 | 0.4627 | 0.4471 |
| Tb927.4.2110 | 105.8635 | 120.0986 | 119.1922 | 161.0526 | 156.2651 | 173.3222 | -0.5075 | 0.9776 |
| Tb927.4.2120 | 12.3097 | 12.0099 | 21.6713 | 4.7719 | 16.0272 | 6.8984 | 0.7193 | 0.2502 |
| Tb927.4.2130 | 209.2651 | 110.4907 | 56.8872 | 265.6373 | 158.9363 | 212.9880 | -0.7547 | 0.9081 |
| Tb927.4.2150 | 4.9239 | 55.2454 | 10.8357 | 15.9064 | 46.0782 | 6.8984 | 0.0471 | 0.0101 |
| Tb927.4.2170 | 177.2598 | 156.1282 | 148.9902 | 40.9590 | 67.4478 | 35.7854 | 1.7382 | 5.6282 |
| Tb927.4.2190 | 66.4724 | 127.3045 | 113.7744 | 177.3566 | 239.0723 | 201.7781 | -1.0086 | 2.5072 |
| Tb927.4.2220 | 2.4619 | 4.8039 | 8.1267 | 35.7895 | 16.3611 | 38.3723 | -2.5711 | 1.7451 |
| Tb927.4.2240 | 184.6457 | 213.7755 | 251.9290 | 171.7894 | 118.8683 | 194.4486 | 0.4228 | 0.6627 |
| Tb927.4.2260 | 7.3858 | 14.4118 | 21.6713 | 82.3158 | 98.1665 | 84.0742 | -2.6205 | 5.2904 |
| Tb927.4.2265 | 324.9764 | 384.3155 | 273.6003 | 158.6666 | 119.2022 | 169.8730 | 1.1380 | 5.2538 |
| Tb927.4.2270 | 361.9055 | 401.1293 | 457.8064 | 520.1401 | 419.3781 | 391.0529 | -0.1257 | 0.2032 |
| Tb927.4.2290 | 1009.3963 | 811.8665 | 642.0125 | 1017.2159 | 897.5227 | 926.9722 | -0.2044 | 0.4878 |
| Tb927.4.2300 | 785.3595 | 934.3671 | 934.5751 | 727.7190 | 788.0035 | 758.3926 | 0.2223 | 0.8556 |
| Tb927.4.2310 | 27.0814 | 16.8138 | 24.3802 | 25.8479 | 49.4172 | 36.2166 | -0.7115 | 0.4475 |
| Tb927.4.2330 | 64.0105 | 120.0986 | 54.1783 | 87.0877 | 79.4682 | 72.4332 | 0.0014 | 0.0009 |
| Tb927.4.2360 | 108.3255 | 31.2256 | 94.8120 | 90.2690 | 75.7953 | 72.0020 | -0.0265 | 0.0124 |
| Tb927.4.2380 | 2166.5090 | 1683.7823 | 1790.5918 | 1836.3968 | 1809.7369 | 1660.3581 | 0.0882 | 0.2451 |
| Tb927.4.2390 | 81.2441 | 86.4710 | 146.2813 | 24.6550 | 44.4087 | 41.3904 | 1.5021 | 2.8715 |
| Tb927.4.2400 | 64.0105 | 134.5104 | 86.6852 | 104.1871 | 92.4902 | 94.4218 | -0.0268 | 0.0151 |
| Tb927.4.2410 | 4.9239 | 9.6079 | 16.2535 | 15.5088 | 13.0221 | 6.0361 | -0.1792 | 0.0400 |
| Tb927.4.2430 | 27.0814 | 108.0887 | 27.0891 | 31.8129 | 46.4121 | 60.7921 | 0.2298 | 0.0944 |
| Tb927.4.2440 | 103.4016 | 144.1183 | 159.8259 | 131.6257 | 162.9431 | 173.3222 | -0.2022 | 0.2177 |
| Tb927.4.2460 | 553.9370 | 689.3659 | 520.1114 | 64.8187 | 86.8139 | 93.9907 | 2.8451 | 42.6039 |
| Tb927.4.2470 | 9.8478 | 14.4118 | 5.4178 | 4.3743 | 6.3441 | 1.7246 | 1.2531 | 0.4036 |
| Tb927.4.2480 | 509.6220 | 319.4623 | 281.7270 | 308.5846 | 420.3798 | 369.9266 | 0.0168 | 0.0143 |
| Tb927.4.250 | 17.2336 | 31.2256 | 24.3802 | 46.1286 | 28.7154 | 19.8329 | -0.3777 | 0.1699 |
| Tb927.4.2520 | 88.6299 | 40.8335 | 67.7228 | 124.4678 | 64.7766 | 65.1036 | -0.3684 | 0.2576 |
| Tb927.4.2530 | 12.3097 | 19.2158 | 78.5585 | 19.4854 | 9.0153 | 36.2166 | 0.7607 | 0.3150 |
| Tb927.4.2540 | 189.5695 | 196.9617 | 167.9526 | 163.0409 | 208.0196 | 153.0582 | 0.0814 | 0.0802 |
| Tb927.4.2550 | 268.3517 | 338.6780 | 444.2618 | 568.6547 | 450.4308 | 530.7455 | -0.5626 | 1.7470 |
| Tb927.4.2580 | 96.0157 | 115.2947 | 100.2298 | 81.1228 | 96.1631 | 85.7988 | 0.2441 | 0.2533 |
| Tb927.4.2590 | 98.4777 | 122.5006 | 119.1922 | 133.6140 | 123.5429 | 120.7220 | -0.1522 | 0.1529 |
| Tb927.4.2620 | 103.4016 | 225.7854 | 167.9526 | 166.6198 | 220.0400 | 180.2206 | -0.1891 | 0.1801 |
| Tb927.4.2660 | 118.1732 | 122.5006 | 157.1170 | 202.0116 | 159.9380 | 172.0288 | -0.4278 | 0.7166 |
| Tb927.4.2670 | 36.9291 | 48.0394 | 40.6337 | 70.3859 | 79.8021 | 68.9840 | -0.8025 | 0.9855 |
| Tb927.4.2710 | 226.4987 | 177.7459 | 132.7368 | 160.2572 | 158.9363 | 179.3583 | 0.1109 | 0.1086 |
| Tb927.4.2740 | 155.1024 | 216.1775 | 289.8537 | 245.7543 | 202.3433 | 119.4285 | 0.2173 | 0.1949 |
| Tb927.4.2750 | 420.9921 | 396.3254 | 552.6183 | 342.3858 | 417.0408 | 350.0937 | 0.3010 | 0.7104 |
| Tb927.4.2770 | 152.6404 | 177.7459 | 97.5209 | 48.1169 | 27.0459 | 30.6116 | 2.0210 | 6.1541 |
| Tb927.4.2810 | 339.7480 | 362.6978 | 306.1072 | 369.8244 | 323.2150 | 250.0669 | 0.0975 | 0.1215 |
| Tb927.4.2820 | 96.0157 | 33.6276 | 32.5070 | 188.8888 | 191.3246 | 150.4713 | -1.7059 | 3.8451 |
| Tb927.4.2830 | 211.7270 | 105.6868 | 238.3844 | 126.8537 | 92.1563 | 89.6792 | 0.8454 | 1.4615 |
| Tb927.4.2840 | 36.9291 | 4.8039 | 18.9624 | 36.1871 | 28.3815 | 39.6658 | -0.7813 | 0.4036 |
| Tb927.4.2870 | 423.4540 | 386.7175 | 360.2855 | 414.3624 | 357.9406 | 372.0823 | 0.0339 | 0.0446 |

| | | | | | | | | |
|---|---|---|---|---|---|---|---|---|
| Tb927.4.2890 | 24.6194 | 12.0099 | 54.1783 | 53.6842 | 61.7715 | 43.1150 | -0.8195 | 0.5734 |
| Tb927.4.2900 | 27.0814 | 14.4118 | 62.3050 | 221.0993 | 206.3501 | 215.5749 | -2.6538 | 9.7303 |
| Tb927.4.2910 | 130.4829 | 19.2158 | 62.3050 | 56.0701 | 59.7681 | 132.7942 | -0.2293 | 0.0955 |
| Tb927.4.2930 | 283.1233 | 165.7361 | 289.8537 | 166.6198 | 211.3586 | 150.4713 | 0.4798 | 0.8083 |
| Tb927.4.2940 | 189.5695 | 285.8347 | 224.8398 | 169.4034 | 198.0026 | 133.2253 | 0.4837 | 0.8851 |
| Tb927.4.2950 | 160.0262 | 136.9124 | 86.6852 | 81.1228 | 81.4716 | 89.6792 | 0.6093 | 0.9336 |
| Tb927.4.2970 | 110.7874 | 172.9420 | 78.5585 | 110.5497 | 171.6245 | 144.4352 | -0.2313 | 0.1972 |
| Tb927.4.2990 | 386.5249 | 297.8445 | 354.8677 | 224.2806 | 222.3773 | 219.4553 | 0.6408 | 2.7004 |
| Tb927.4.3000 | 2.4619 | 2.4020 | 8.1267 | 0.3977 | 0.6678 | 0.4311 | 3.0937 | 0.7528 |
| Tb927.4.3070 | 34.4672 | 81.6670 | 59.5961 | 73.9649 | 84.1427 | 79.3316 | -0.4332 | 0.3766 |
| Tb927.4.3090 | 71.3963 | 50.4414 | 54.1783 | 74.3625 | 48.0816 | 78.0381 | -0.1853 | 0.1152 |
| Tb927.4.3120 | 339.7480 | 511.6200 | 338.6142 | 294.2689 | 275.4673 | 294.9065 | 0.4632 | 1.2422 |
| Tb927.4.3130 | 59.0866 | 21.6177 | 46.0515 | 44.5380 | 55.0935 | 57.7741 | -0.3157 | 0.1893 |
| Tb927.4.3180 | 36.9291 | 4.8039 | 29.7980 | 47.3216 | 3.6729 | 21.1263 | -0.0135 | 0.0030 |
| Tb927.4.320 | 679.4960 | 737.4054 | 663.6838 | 664.8886 | 545.2584 | 719.1580 | 0.1103 | 0.2222 |
| Tb927.4.330 | 96.0157 | 136.9124 | 65.0139 | 135.6023 | 138.2345 | 80.1939 | -0.2449 | 0.1899 |
| Tb927.4.3300 | 369.2913 | 271.4228 | 463.2242 | 211.5555 | 244.0808 | 271.6244 | 0.5995 | 1.6036 |
| Tb927.4.3320 | 64.0105 | 28.8237 | 78.5585 | 226.2689 | 168.2855 | 208.2454 | -1.8237 | 5.7573 |
| Tb927.4.3330 | 56.6247 | 19.2158 | 16.2535 | 31.4152 | 16.0272 | 27.5936 | 0.3018 | 0.1152 |
| Tb927.4.3340 | 91.0919 | 108.0887 | 97.5209 | 88.2807 | 131.5565 | 77.6070 | -0.0052 | 0.0030 |
| Tb927.4.3350 | 263.4278 | 269.0209 | 335.9053 | 249.3332 | 270.4588 | 285.8524 | 0.1057 | 0.1498 |
| Tb927.4.3360 | 68.9344 | 48.0394 | 24.3802 | 22.2690 | 50.7528 | 35.3543 | 0.3867 | 0.2047 |
| Tb927.4.3370 | 588.4042 | 730.1995 | 842.4721 | 754.7599 | 566.6280 | 695.4447 | 0.0988 | 0.1607 |
| Tb927.4.3390 | 44.3150 | 60.0493 | 18.9624 | 62.0351 | 74.4597 | 64.2413 | -0.6927 | 0.6008 |
| Tb927.4.3410 | 29.5433 | 62.4513 | 35.2159 | 77.5438 | 102.1733 | 83.2119 | -1.0428 | 1.3995 |
| Tb927.4.3420 | 44.3150 | 48.0394 | 8.1267 | 48.5146 | 39.4002 | 27.5936 | -0.1914 | 0.0712 |
| Tb927.4.3440 | 64.0105 | 60.0493 | 70.4318 | 1.5906 | 7.6797 | 14.2279 | 3.0540 | 4.4300 |
| Tb927.4.3470 | 214.1890 | 281.0307 | 203.1685 | 255.6958 | 252.7621 | 251.3604 | -0.1189 | 0.1590 |
| Tb927.4.3490 | 39.3911 | 43.2355 | 13.5446 | 28.2339 | 36.3951 | 35.7854 | -0.0528 | 0.0182 |
| Tb927.4.3510 | 49.2388 | 45.6375 | 29.7980 | 25.8479 | 43.0731 | 40.9592 | 0.1861 | 0.0915 |
| Tb927.4.3530 | 216.6509 | 314.6583 | 314.2340 | 158.2689 | 243.7469 | 289.7327 | 0.2892 | 0.3689 |
| Tb927.4.3580 | 17.2336 | 40.8335 | 24.3802 | 23.4620 | 17.6967 | 14.2279 | 0.5767 | 0.2935 |
| Tb927.4.3600 | 19.6955 | 26.4217 | 29.7980 | 27.0409 | 18.0306 | 17.2460 | 0.2824 | 0.1176 |
| Tb927.4.3610 | 59.0866 | 26.4217 | 24.3802 | 15.9064 | 28.3815 | 31.0428 | 0.5478 | 0.2970 |
| Tb927.4.3650 | 41.8530 | 33.6276 | 75.8496 | 29.0292 | 51.4206 | 34.4920 | 0.3875 | 0.2329 |
| Tb927.4.3680 | 140.3307 | 160.9321 | 140.8635 | 111.7426 | 102.5072 | 127.1892 | 0.3750 | 0.5735 |
| Tb927.4.3690 | 317.5905 | 184.9518 | 205.8774 | 159.4619 | 196.6670 | 195.7420 | 0.3609 | 0.5532 |
| Tb927.4.3700 | 768.1259 | 557.2575 | 831.6364 | 618.3623 | 669.4691 | 601.4540 | 0.1891 | 0.4284 |
| Tb927.4.3730 | 98.4777 | 146.5203 | 130.0278 | 67.6023 | 91.4885 | 82.3496 | 0.6345 | 1.0166 |
| Tb927.4.3760 | 206.8031 | 230.5893 | 165.2437 | 759.1341 | 774.3136 | 898.0851 | -2.0076 | 29.3298 |
| Tb927.4.3790 | 91.0919 | 148.9223 | 100.2298 | 140.3742 | 173.2940 | 112.9613 | -0.3250 | 0.3493 |
| Tb927.4.3800 | 376.6771 | 377.1096 | 354.8677 | 102.5964 | 105.1784 | 134.0876 | 1.6995 | 15.4401 |
| Tb927.4.3830 | 128.0210 | 60.0493 | 119.1922 | 64.4210 | 61.7715 | 87.5234 | 0.5221 | 0.5378 |
| Tb927.4.3840 | 155.1024 | 204.1676 | 127.3189 | 278.7601 | 195.6653 | 303.0983 | -0.6717 | 1.4036 |
| Tb927.4.3850 | 32.0052 | 45.6375 | 43.3426 | 30.2222 | 33.3900 | 49.1511 | 0.1025 | 0.0450 |
| Tb927.4.3860 | 19.6955 | 26.4217 | 27.0891 | 24.2573 | 32.0544 | 10.3476 | 0.1302 | 0.0402 |
| Tb927.4.3870 | 497.3123 | 449.1687 | 495.7312 | 313.7542 | 332.8981 | 344.9199 | 0.5399 | 2.8213 |
| Tb927.4.3880 | 416.0682 | 458.7766 | 493.0223 | 290.2923 | 328.8913 | 369.0643 | 0.4684 | 1.6958 |
| Tb927.4.390 | 22.1575 | 19.2158 | 8.1267 | 11.9298 | 8.0136 | 15.9525 | 0.4752 | 0.1661 |
| Tb927.4.3910 | 22.1575 | 26.4217 | 16.2535 | 42.9473 | 21.3696 | 55.6183 | -0.8797 | 0.5568 |
| Tb927.4.3920 | 2.4619 | 21.6177 | 2.7089 | 0.7953 | 0.6678 | 15.9525 | 0.6362 | 0.1045 |
| Tb927.4.3940 | 199.4173 | 192.1578 | 200.4596 | 144.3508 | 198.3365 | 231.5275 | 0.0441 | 0.0360 |
| Tb927.4.3960 | 49.2388 | 2.4020 | 32.5070 | 37.7778 | 44.0748 | 49.5822 | -0.6476 | 0.3018 |
| Tb927.4.3980 | 388.9869 | 391.5214 | 474.0599 | 1306.3152 | 1347.6196 | 1191.6982 | -1.6191 | 33.8168 |
| Tb927.4.4040 | 243.7323 | 242.5992 | 260.0557 | 240.1870 | 238.4045 | 279.8163 | -0.0232 | 0.0232 |
| Tb927.4.4050 | 9.8478 | 14.4118 | 5.4178 | 20.2807 | 6.6780 | 9.0541 | -0.2683 | 0.0641 |
| Tb927.4.4060 | 196.9554 | 170.5400 | 89.3941 | 124.0701 | 124.2107 | 87.9546 | 0.4457 | 0.5103 |
| Tb927.4.4070 | 177.2598 | 225.7854 | 178.7883 | 153.4970 | 156.9329 | 133.2253 | 0.3921 | 0.7260 |
| Tb927.4.4080 | 46.7769 | 60.0493 | 81.2674 | 68.0000 | 69.4512 | 83.2119 | -0.2348 | 0.1758 |
| Tb927.4.410 | 152.6404 | 112.8927 | 127.3189 | 345.1694 | 327.2218 | 356.1298 | -1.3884 | 9.0398 |
| Tb927.4.4110 | 34.4672 | 36.0296 | 32.5070 | 73.1696 | 53.0901 | 29.3182 | -0.5949 | 0.4006 |
| Tb927.4.4170 | 1009.3963 | 1292.2609 | 1373.4191 | 1034.7130 | 940.9296 | 1014.9268 | 0.2967 | 1.2361 |
| Tb927.4.420 | 19.6955 | 36.0296 | 46.0515 | 3.9766 | 7.0119 | 2.1557 | 2.9341 | 3.3123 |
| Tb927.4.4200 | 1693.8162 | 2164.1767 | 2026.2673 | 2287.7416 | 2373.0259 | 2231.2005 | -0.2282 | 1.1936 |
| Tb927.4.4220 | 297.8950 | 266.6189 | 97.5209 | 153.0993 | 157.2668 | 137.9680 | 0.5659 | 0.7006 |
| Tb927.4.4230 | 233.8845 | 261.8149 | 222.1309 | 309.7776 | 271.7944 | 245.7554 | -0.2036 | 0.3418 |
| Tb927.4.4240 | 39.3911 | 31.2256 | 27.0891 | 35.3918 | 21.7035 | 17.2460 | 0.3963 | 0.2008 |
| Tb927.4.4260 | 32.0052 | 14.4118 | 37.9248 | 29.8245 | 26.7120 | 16.8148 | 0.1932 | 0.0728 |
| Tb927.4.4280 | 39.3911 | 21.6177 | 24.3802 | 27.8362 | 19.3662 | 18.5394 | 0.3787 | 0.1819 |
| Tb927.4.430 | 100.9396 | 117.6966 | 157.1170 | 213.9414 | 189.6551 | 209.5388 | -0.7108 | 1.7273 |

| | | | | | | | | |
|---|---|---|---|---|---|---|---|---|
| Tb927.4.4310 | 684.4199 | 554.8555 | 623.0501 | 949.6136 | 708.5354 | 923.9541 | -0.4712 | 1.9766 |
| Tb927.4.4320 | 108.3255 | 115.2947 | 59.5961 | 27.0409 | 52.7562 | 36.6477 | 1.2836 | 1.9730 |
| Tb927.4.4330 | 300.3569 | 319.4623 | 390.0835 | 440.2103 | 402.3493 | 441.9286 | -0.3493 | 1.0268 |
| Tb927.4.4380 | 4.9239 | 19.2158 | 10.8357 | 3.5789 | 16.0272 | 4.3115 | 0.5439 | 0.1347 |
| Tb927.4.440 | 145.2546 | 127.3045 | 130.0278 | 159.8596 | 194.3297 | 156.9385 | -0.3450 | 0.5317 |
| Tb927.4.4410 | 600.7139 | 518.8259 | 755.7869 | 473.6138 | 463.1190 | 425.1138 | 0.4589 | 1.7577 |
| Tb927.4.4470 | 2072.9552 | 2397.1679 | 3093.5792 | 3377.7294 | 3003.7626 | 3271.9962 | -0.3529 | 1.6984 |
| Tb927.4.4480 | 226.4987 | 271.4228 | 197.7507 | 151.1110 | 115.8632 | 101.7514 | 0.9176 | 2.7575 |
| Tb927.4.450 | 7.3858 | 12.0099 | 2.7089 | 2.3860 | 4.6746 | 3.0180 | 1.1396 | 0.3080 |
| Tb927.4.4500 | 709.0393 | 502.0121 | 463.2242 | 581.3798 | 431.3985 | 596.7114 | 0.0586 | 0.0671 |
| Tb927.4.4530 | 187.1076 | 146.5203 | 238.3844 | 133.6140 | 112.1903 | 168.5796 | 0.4632 | 0.7104 |
| Tb927.4.4540 | 243.7323 | 122.5006 | 143.5724 | 189.2865 | 195.9992 | 190.5682 | -0.1748 | 0.1761 |
| Tb927.4.4550 | 423.4540 | 381.9135 | 411.7548 | 340.3975 | 326.8879 | 293.1819 | 0.3408 | 1.0568 |
| Tb927.4.4570 | 73.8583 | 136.9124 | 165.2437 | 124.4678 | 125.8802 | 123.7400 | 0.0037 | 0.0024 |
| Tb927.4.4580 | 46.7769 | 69.6572 | 32.5070 | 37.3801 | 23.3730 | 19.4017 | 0.8989 | 0.7480 |
| Tb927.4.460 | 4.9239 | 14.4118 | 8.1267 | 121.2865 | 170.9567 | 141.4172 | -3.9722 | 10.9794 |
| Tb927.4.4610 | 228.9606 | 249.8051 | 192.3329 | 229.0525 | 249.0892 | 218.5930 | -0.0520 | 0.0568 |
| Tb927.4.4630 | 677.0341 | 653.3364 | 788.2938 | 796.5142 | 735.5813 | 774.7763 | -0.1244 | 0.3318 |
| Tb927.4.4650 | 374.2152 | 559.6594 | 406.3370 | 420.7249 | 424.3866 | 447.5335 | 0.0540 | 0.0698 |
| Tb927.4.4670 | 73.8583 | 91.2749 | 62.3050 | 46.9240 | 65.7783 | 103.9071 | 0.0744 | 0.0369 |
| Tb927.4.4690 | 433.3018 | 381.9135 | 308.8161 | 341.5905 | 290.1589 | 306.5475 | 0.2631 | 0.5608 |
| Tb927.4.4720 | 1019.2440 | 871.9158 | 1126.9080 | 990.1750 | 903.5329 | 991.6447 | 0.0636 | 0.1347 |
| Tb927.4.4740 | 41.8530 | 16.8138 | 27.0891 | 13.5205 | 11.0187 | 31.0428 | 0.6293 | 0.2891 |
| Tb927.4.4750 | 113.2493 | 110.4907 | 159.8259 | 211.9531 | 233.7299 | 211.2634 | -0.7819 | 2.1932 |
| Tb927.4.4760 | 68.9344 | 50.4414 | 24.3802 | 60.4444 | 38.3985 | 73.2955 | -0.2517 | 0.1319 |
| Tb927.4.4780 | 108.3255 | 64.8532 | 73.1407 | 11.5322 | 9.0153 | 7.7607 | 3.1209 | 9.8395 |
| Tb927.4.4790 | 731.1968 | 891.1316 | 845.1810 | 868.0932 | 932.5821 | 891.1867 | -0.1258 | 0.3623 |
| Tb927.4.480 | 1558.4093 | 1433.9772 | 1571.1698 | 1528.6075 | 1789.3690 | 1757.3668 | -0.1539 | 0.6157 |
| Tb927.4.4810 | 219.1128 | 285.8347 | 279.0181 | 312.9589 | 287.4877 | 367.7708 | -0.3044 | 0.6127 |
| Tb927.4.4815 | 4.9239 | 31.2256 | 16.2535 | 53.6842 | 33.3900 | 31.4739 | -1.1729 | 0.7528 |
| Tb927.4.490 | 68.9344 | 105.6868 | 67.7228 | 53.2865 | 93.8258 | 91.8349 | 0.0229 | 0.0123 |
| Tb927.4.4910 | 216.6509 | 225.7854 | 186.9150 | 56.8655 | 80.4699 | 78.4693 | 1.5448 | 7.3260 |
| Tb927.4.4920 | 24.6194 | 57.6473 | 67.7228 | 60.4444 | 89.1512 | 53.8937 | -0.4460 | 0.3125 |
| Tb927.4.4940 | 78.7821 | 180.1479 | 94.8120 | 132.0233 | 81.4716 | 71.5709 | 0.3142 | 0.2395 |
| Tb927.4.4950 | 4.9239 | 4.8039 | 2.7089 | 0.7953 | 10.0170 | 1.2934 | 0.0347 | 0.0047 |
| Tb927.4.4960 | 364.3674 | 333.8741 | 381.9568 | 315.3449 | 266.7859 | 331.9854 | 0.2407 | 0.5184 |
| Tb927.4.4970 | 54.1627 | 14.4118 | 43.3426 | 108.5614 | 97.4987 | 90.5415 | -1.4120 | 2.1379 |
| Tb927.4.4980 | 49.2388 | 67.2552 | 46.0515 | 77.1462 | 62.7732 | 76.7447 | -0.4099 | 0.3700 |
| Tb927.4.5030 | 32.0052 | 38.4316 | 10.8357 | 41.7544 | 36.3951 | 72.4332 | -0.8771 | 0.6057 |
| Tb927.4.5040 | 7.3858 | 45.6375 | 13.5446 | 15.5088 | 32.3883 | 10.3476 | 0.1960 | 0.0521 |
| Tb927.4.5060 | 253.5800 | 165.7361 | 430.7172 | 173.3800 | 135.5633 | 164.2681 | 0.8418 | 1.6177 |
| Tb927.4.5070 | 283.1233 | 326.6682 | 216.7131 | 273.1929 | 272.1283 | 212.9880 | 0.1266 | 0.1559 |
| Tb927.4.5080 | 41.8530 | 2.4020 | 54.1783 | 36.9824 | 45.4104 | 38.8035 | -0.3091 | 0.1091 |
| Tb927.4.5100 | 19.6955 | 84.0690 | 59.5961 | 24.6550 | 54.0918 | 26.3001 | 0.6347 | 0.3689 |
| Tb927.4.5110 | 46.7769 | 16.8138 | 24.3802 | 44.5380 | 24.7086 | 53.0314 | -0.4721 | 0.2428 |
| Tb927.4.5120 | 307.7428 | 257.0110 | 227.5487 | 235.8128 | 252.4282 | 267.3129 | 0.0706 | 0.0856 |
| Tb927.4.5130 | 7.3858 | 4.8039 | 16.2535 | 30.2222 | 43.0731 | 24.1444 | -1.7982 | 1.2873 |
| Tb927.4.5140 | 51.7008 | 45.6375 | 67.7228 | 66.4093 | 63.7749 | 53.8937 | -0.1627 | 0.1035 |
| Tb927.4.5160 | 187.1076 | 319.4623 | 249.2200 | 373.8010 | 340.2439 | 297.4934 | -0.4198 | 0.8684 |
| Tb927.4.520 | 211.7270 | 295.4425 | 308.8161 | 158.6666 | 141.2396 | 181.0829 | 0.7624 | 2.3985 |
| Tb927.4.5200 | 113.2493 | 158.5301 | 230.2576 | 102.9941 | 117.5327 | 81.0562 | 0.7303 | 1.2164 |
| Tb927.4.5210 | 19.6955 | 28.8237 | 89.3941 | 80.3274 | 45.7443 | 65.9659 | -0.4881 | 0.2739 |
| Tb927.4.5220 | 29.5433 | 12.0099 | 5.4178 | 888.7715 | 873.4819 | 849.3652 | -5.7729 | 54.7714 |
| Tb927.4.5290 | 12.3097 | 7.2059 | 5.4178 | 2.3860 | 1.6695 | 0.8623 | 2.3413 | 0.8659 |
| Tb927.4.5300 | 24.6194 | 9.6079 | 13.5446 | 8.7485 | 8.3475 | 6.8984 | 0.9931 | 0.4420 |
| Tb927.4.5335 | 224.0367 | 257.0110 | 105.6476 | 142.7602 | 132.5582 | 131.0696 | 0.5343 | 0.7532 |
| Tb927.4.5370 | 108.3255 | 72.0592 | 40.6337 | 41.3567 | 62.4393 | 41.8215 | 0.6048 | 0.5143 |
| Tb927.4.5390 | 49.2388 | 19.2158 | 59.5961 | 77.1462 | 43.0731 | 48.2888 | -0.4027 | 0.2361 |
| Tb927.4.550 | 177.2598 | 187.3538 | 127.3189 | 72.7719 | 79.8021 | 99.1645 | 0.9706 | 2.4921 |
| Tb927.4.570 | 145.2546 | 177.7459 | 165.2437 | 172.9824 | 149.5871 | 149.6090 | 0.0485 | 0.0434 |
| Tb927.4.5790 | 71.3963 | 81.6670 | 54.1783 | 135.9999 | 103.1750 | 44.4084 | -0.4506 | 0.3242 |
| Tb927.4.580 | 81.2441 | 132.1085 | 135.4457 | 109.3567 | 120.5378 | 109.5121 | 0.0370 | 0.0241 |
| Tb927.4.600 | 366.8294 | 381.9135 | 314.2340 | 277.9648 | 303.1810 | 247.9112 | 0.3594 | 0.9586 |
| Tb927.4.610 | 105.8635 | 98.4808 | 94.8120 | 120.8888 | 137.9006 | 115.9793 | -0.3251 | 0.4142 |
| Tb927.4.630 | 59.0866 | 43.2355 | 83.9763 | 70.3859 | 109.5191 | 82.3496 | -0.5011 | 0.4724 |
| Tb927.4.650 | 182.1837 | 232.9913 | 208.5863 | 179.7426 | 199.0043 | 204.7962 | 0.0966 | 0.1129 |
| Tb927.4.660 | 841.9842 | 941.5730 | 731.4066 | 746.0113 | 753.2779 | 760.5483 | 0.1562 | 0.4614 |
| Tb927.4.690 | 118.1732 | 86.4710 | 70.4318 | 156.2806 | 140.5718 | 135.8122 | -0.6496 | 1.1221 |
| Tb927.4.700 | 137.8688 | 72.0592 | 100.2298 | 93.8479 | 120.5378 | 119.4285 | -0.1069 | 0.0766 |
| Tb927.4.720 | 169.8740 | 153.7262 | 173.3705 | 55.6725 | 87.1478 | 71.5709 | 1.2104 | 3.7164 |

| | | | | | | | | |
|---|---|---|---|---|---|---|---|---|
| Tb927.4.740 | 425.9160 | 261.8149 | 216.7131 | 319.3215 | 313.1980 | 303.5295 | -0.0473 | 0.0412 |
| Tb927.4.760 | 2324.0733 | 2373.1482 | 2169.8397 | 2045.5663 | 2212.0862 | 2192.8282 | 0.0909 | 0.3894 |
| Tb927.4.770 | 2390.5458 | 2658.9829 | 2373.0082 | 2410.6187 | 2526.2859 | 2476.5248 | 0.0023 | 0.0059 |
| Tb927.4.780 | 155.1024 | 141.7163 | 200.4596 | 256.8888 | 208.0196 | 193.5863 | -0.4088 | 0.7160 |
| Tb927.4.790 | 39.3911 | 12.0099 | 2.7089 | 81.9181 | 89.4851 | 84.9365 | -2.2288 | 2.9361 |
| Tb927.4.820 | 24.6194 | 122.5006 | 67.7228 | 87.8830 | 93.4919 | 62.0856 | -0.1790 | 0.0870 |
| Tb927.4.830 | 142.7926 | 204.1676 | 203.1685 | 200.4210 | 256.1011 | 202.2093 | -0.2619 | 0.3733 |
| Tb927.4.840 | 420.9921 | 384.3155 | 558.0362 | 386.9238 | 415.0374 | 369.0643 | 0.2160 | 0.4480 |
| Tb927.4.880 | 768.1259 | 732.6014 | 866.8523 | 659.3213 | 704.1947 | 605.3344 | 0.2642 | 1.0023 |
| Tb927.4.900 | 7.3858 | 72.0592 | 75.8496 | 48.5146 | 64.1088 | 52.6003 | -0.0929 | 0.0299 |
| Tb927.4.910 | 216.6509 | 158.5301 | 97.5209 | 104.9824 | 151.2566 | 149.6090 | 0.2234 | 0.2005 |
| Tb927.4.920 | 169.8740 | 115.2947 | 105.6476 | 251.3215 | 186.3161 | 200.4847 | -0.7046 | 1.4975 |
| Tb927.4.950 | 46.7769 | 64.8532 | 78.5585 | 40.1637 | 53.7579 | 31.9051 | 0.5903 | 0.5212 |
| Tb927.4.960 | 128.0210 | 151.3242 | 227.5487 | 75.9532 | 97.4987 | 83.6431 | 0.9745 | 2.3010 |
| Tb927.4.980 | 125.5590 | 141.7163 | 113.7744 | 144.3508 | 144.9125 | 128.9138 | -0.1323 | 0.1339 |
| Tb927.5.1000 | 46.7769 | 105.6868 | 86.6852 | 108.5614 | 109.8530 | 107.3563 | -0.4461 | 0.4740 |
| Tb927.5.1010 | 152.6404 | 165.7361 | 167.9526 | 91.8596 | 77.7987 | 68.5528 | 1.0289 | 3.1247 |
| Tb927.5.1030 | 49.2388 | 38.4316 | 2.7089 | 41.3567 | 56.7630 | 44.8396 | -0.6509 | 0.3251 |
| Tb927.5.1050 | 44.3150 | 52.8434 | 40.6337 | 33.8012 | 50.0850 | 57.3429 | -0.0329 | 0.0143 |
| Tb927.5.1060 | 238.8084 | 199.3637 | 243.8022 | 174.9707 | 207.0179 | 199.6224 | 0.2278 | 0.3713 |
| Tb927.5.1070 | 41.8530 | 28.8237 | 13.5446 | 156.2806 | 138.5684 | 134.0876 | -2.3350 | 6.9812 |
| Tb927.5.1090 | 322.5144 | 377.1096 | 362.9944 | 405.6138 | 395.3374 | 376.3938 | -0.1482 | 0.3033 |
| Tb927.5.1130 | 34.4672 | 48.0394 | 78.5585 | 19.4854 | 41.7375 | 43.9773 | 0.6090 | 0.4089 |
| Tb927.5.1140 | 755.8162 | 662.9442 | 663.6838 | 810.0347 | 625.3943 | 818.3224 | -0.1131 | 0.2241 |
| Tb927.5.1145 | 96.0157 | 108.0887 | 243.8022 | 185.3099 | 189.9890 | 187.5502 | -0.3363 | 0.3370 |
| Tb927.5.1150 | 81.2441 | 100.8828 | 86.6852 | 71.1813 | 93.1580 | 97.0087 | 0.0416 | 0.0252 |
| Tb927.5.1160 | 132.9449 | 148.9223 | 94.8120 | 190.0818 | 181.3076 | 185.8256 | -0.5597 | 1.1273 |
| Tb927.5.1170 | 152.6404 | 196.9617 | 97.5209 | 89.0760 | 101.5055 | 109.9432 | 0.5780 | 0.8642 |
| Tb927.5.1200 | 423.4540 | 441.9628 | 341.3231 | 404.8185 | 493.8378 | 450.1204 | -0.1586 | 0.3046 |
| Tb927.5.1210 | 103.4016 | 158.5301 | 86.6852 | 69.1929 | 83.4749 | 72.0020 | 0.6372 | 0.9070 |
| Tb927.5.1220 | 10364.7762 | 10667.1571 | 10743.5508 | 10119.6677 | 9646.0313 | 10089.7689 | 0.0899 | 0.7217 |
| Tb927.5.1260 | 132.9449 | 132.1085 | 105.6476 | 192.8654 | 185.6483 | 212.9880 | -0.6706 | 1.6710 |
| Tb927.5.1280 | 374.2152 | 468.3845 | 409.0459 | 578.5962 | 615.7112 | 449.2581 | -0.3931 | 1.1395 |
| Tb927.5.1310 | 381.6010 | 427.5510 | 360.2855 | 326.0817 | 383.3170 | 347.5068 | 0.1469 | 0.2815 |
| Tb927.5.1330 | 238.8084 | 201.7656 | 246.5111 | 207.1812 | 179.9720 | 147.8844 | 0.3590 | 0.6420 |
| Tb927.5.1340 | 78.7821 | 100.8828 | 51.4694 | 107.7660 | 99.5021 | 121.5843 | -0.5014 | 0.5878 |
| Tb927.5.1350 | 770.5879 | 557.2575 | 701.6086 | 639.0406 | 710.8727 | 632.9280 | 0.0323 | 0.0469 |
| Tb927.5.1370 | 27.0814 | 24.0197 | 29.7980 | 40.1637 | 35.3934 | 34.9231 | -0.4521 | 0.2799 |
| Tb927.5.1380 | 374.2152 | 355.4918 | 297.9805 | 420.3273 | 314.5336 | 309.1344 | -0.0210 | 0.0207 |
| Tb927.5.140 | 49.2388 | 14.4118 | 37.9248 | 65.2163 | 61.7715 | 46.9953 | -0.7813 | 0.6215 |
| Tb927.5.1460 | 137.8688 | 117.6966 | 43.3426 | 67.2046 | 74.7936 | 67.6905 | 0.5169 | 0.4656 |
| Tb927.5.1470 | 2063.1075 | 1782.2631 | 1665.9818 | 1550.8765 | 1534.9374 | 1504.7130 | 0.2645 | 1.5908 |
| Tb927.5.1480 | 88.6299 | 168.1380 | 100.2298 | 149.1227 | 220.3739 | 142.7106 | -0.5188 | 0.6616 |
| Tb927.5.1500 | 14.7717 | 21.6177 | 10.8357 | 22.6667 | 23.0391 | 24.5755 | -0.5653 | 0.2646 |
| Tb927.5.1510 | 137.8688 | 156.1282 | 108.3565 | 198.4327 | 204.0128 | 184.1010 | -0.5400 | 1.1449 |
| Tb927.5.1520 | 236.3464 | 237.7952 | 178.7883 | 142.7602 | 134.5616 | 190.9994 | 0.4831 | 0.9132 |
| Tb927.5.1530 | 243.7323 | 374.7076 | 262.7646 | 131.6257 | 201.0077 | 165.1304 | 0.8245 | 2.3010 |
| Tb927.5.1540 | 2090.1888 | 2243.4417 | 1985.6336 | 1496.7946 | 1704.5585 | 1463.7538 | 0.4380 | 4.2622 |
| Tb927.5.1550 | 39.3911 | 60.0493 | 67.7228 | 185.7075 | 103.1750 | 121.1531 | -1.2973 | 2.4671 |
| Tb927.5.1560 | 78.7821 | 88.8730 | 165.2437 | 78.3391 | 79.1343 | 69.4151 | 0.5466 | 0.6299 |
| Tb927.5.1570 | 29.5433 | 55.2454 | 70.4318 | 74.7602 | 82.8071 | 73.7266 | -0.5816 | 0.5581 |
| Tb927.5.1580 | 113.2493 | 110.4907 | 54.1783 | 351.1343 | 272.7961 | 277.6605 | -1.6893 | 7.4778 |
| Tb927.5.1590 | 76.3202 | 33.6276 | 29.7980 | 71.5789 | 74.1258 | 67.2594 | -0.6036 | 0.5127 |
| Tb927.5.1600 | 113.2493 | 240.1972 | 205.8774 | 93.8479 | 114.8615 | 93.1284 | 0.8887 | 1.8207 |
| Tb927.5.1620 | 465.3071 | 367.5017 | 357.5766 | 314.5496 | 298.5064 | 266.0195 | 0.4380 | 1.3559 |
| Tb927.5.1640 | 17.2336 | 16.8138 | 51.4694 | 42.9473 | 54.7596 | 42.6838 | -0.7306 | 0.4819 |
| Tb927.5.1650 | 440.6876 | 403.5313 | 392.7925 | 306.9940 | 370.9627 | 304.8229 | 0.3315 | 0.9337 |
| Tb927.5.1700 | 297.8950 | 317.0603 | 184.2061 | 289.4969 | 259.7740 | 284.5589 | -0.0569 | 0.0568 |
| Tb927.5.1710 | 100.9396 | 62.4513 | 111.0655 | 93.0526 | 116.5310 | 65.5348 | -0.0088 | 0.0050 |
| Tb927.5.1720 | 71.3963 | 28.8237 | 24.3802 | 48.9123 | 52.4223 | 43.1150 | -0.2092 | 0.1010 |
| Tb927.5.1730 | 39.3911 | 55.2454 | 43.3426 | 10.3392 | 12.0204 | 7.3295 | 2.2122 | 3.4783 |
| Tb927.5.1750 | 125.5590 | 103.2848 | 78.5585 | 143.1578 | 117.1988 | 177.6337 | -0.5061 | 0.6898 |
| Tb927.5.1800 | 14.7717 | 2.4020 | 5.4178 | 38.1754 | 25.0425 | 31.0428 | -2.0576 | 1.4387 |
| Tb927.5.1830 | 4.9239 | 9.6079 | 2.7089 | 4.3743 | 5.0085 | 7.3295 | 0.0591 | 0.0102 |
| Tb927.5.1860 | 260.9659 | 232.9913 | 227.5487 | 155.8830 | 165.2804 | 130.2073 | 0.6761 | 2.0920 |
| Tb927.5.1870 | 322.5144 | 187.3538 | 338.6142 | 245.7543 | 318.2065 | 303.0983 | -0.0341 | 0.0275 |
| Tb927.5.1880 | 100.9396 | 168.1380 | 167.9526 | 164.2338 | 138.2345 | 237.5636 | -0.3054 | 0.3251 |
| Tb927.5.1890 | 103.4016 | 79.2651 | 100.2298 | 38.1754 | 53.4240 | 67.6905 | 0.8283 | 1.1552 |
| Tb927.5.1910 | 433.3018 | 499.6102 | 379.2479 | 528.8886 | 437.7426 | 459.6057 | -0.1179 | 0.2074 |
| Tb927.5.1920 | 2.4619 | 7.2059 | 10.8357 | 0.7953 | 4.3407 | 12.0722 | 0.2497 | 0.0390 |

| | | | | | | | | |
|---|---|---|---|---|---|---|---|---|
| Tb927.5.1930 | 34.4672 | 36.0296 | 67.7228 | 31.8129 | 35.3934 | 30.6116 | 0.4905 | 0.3425 |
| Tb927.5.1940 | 59.0866 | 28.8237 | 48.7604 | 52.4912 | 35.7273 | 39.6658 | 0.0942 | 0.0420 |
| Tb927.5.1960 | 137.8688 | 40.8335 | 27.0891 | 77.9415 | 61.4376 | 77.6070 | -0.0719 | 0.0263 |
| Tb927.5.1970 | 24.6194 | 28.8237 | 8.1267 | 34.9941 | 10.6848 | 32.3362 | -0.3297 | 0.1102 |
| Tb927.5.1990 | 1405.7689 | 1539.6640 | 1500.7381 | 277.1695 | 283.8148 | 321.2066 | 2.3344 | 93.4001 |
| Tb927.5.2010 | 4527.5115 | 4148.2054 | 4380.3131 | 5511.5763 | 5476.2906 | 5243.6445 | -0.3143 | 4.9380 |
| Tb927.5.2030 | 120.6352 | 50.4414 | 113.7744 | 42.1520 | 92.4902 | 57.7741 | 0.5614 | 0.4622 |
| Tb927.5.2060 | 248.6562 | 199.3637 | 338.6142 | 445.7776 | 372.6322 | 350.0937 | -0.5751 | 1.5239 |
| Tb927.5.2070 | 44.3150 | 81.6670 | 27.0891 | 36.9824 | 36.7290 | 53.8937 | 0.2712 | 0.1420 |
| Tb927.5.2080 | 214.1890 | 120.0986 | 257.3468 | 172.9824 | 210.6908 | 189.7059 | 0.0408 | 0.0285 |
| Tb927.5.2100 | 145.2546 | 76.8631 | 148.9902 | 100.2105 | 115.5293 | 112.5301 | 0.1730 | 0.1458 |
| Tb927.5.2110 | 32.0052 | 57.6473 | 89.3941 | 86.6900 | 76.4631 | 97.4399 | -0.5482 | 0.5029 |
| Tb927.5.2130 | 1784.9080 | 1693.3902 | 2001.8871 | 1717.4963 | 1711.2365 | 1882.8314 | 0.0442 | 0.1153 |
| Tb927.5.2160 | 12.3097 | 4.8039 | 5.4178 | 54.0818 | 43.7409 | 48.7199 | -2.6954 | 3.1189 |
| Tb927.5.2170 | 14.7717 | 4.8039 | 5.4178 | 49.7076 | 36.0612 | 56.4806 | -2.5010 | 2.6541 |
| Tb927.5.2180 | 2.4619 | 12.0099 | 16.2535 | 16.3041 | 17.0289 | 27.1624 | -0.9864 | 0.4186 |
| Tb927.5.2260 | 12.3097 | 7.2059 | 2.7089 | 49.3099 | 40.4019 | 46.1330 | -2.5930 | 2.7579 |
| Tb927.5.2300 | 337.2861 | 386.7175 | 268.1824 | 192.8654 | 198.6704 | 229.3717 | 0.6794 | 2.4146 |
| Tb927.5.2320 | 36.9291 | 24.0197 | 21.6713 | 37.3801 | 33.3900 | 23.2821 | -0.1851 | 0.0777 |
| Tb927.5.2360 | 4.9239 | 12.0099 | 48.7604 | 126.0584 | 157.9346 | 143.1418 | -2.7297 | 5.5017 |
| Tb927.5.2370 | 411.1443 | 362.6978 | 287.1448 | 158.2689 | 138.9023 | 121.5843 | 1.3427 | 8.3418 |
| Tb927.5.2380 | 61.5486 | 76.8631 | 43.3426 | 38.1754 | 54.7596 | 41.8215 | 0.4349 | 0.3468 |
| Tb927.5.2410 | 155.1024 | 45.6375 | 127.3189 | 59.6491 | 65.4444 | 68.5528 | 0.7580 | 0.8100 |
| Tb927.5.2420 | 172.3359 | 204.1676 | 279.0181 | 287.1110 | 221.3756 | 219.8864 | -0.1554 | 0.1803 |
| Tb927.5.2430 | 388.9869 | 360.2958 | 541.7827 | 333.6373 | 377.6407 | 365.6151 | 0.2584 | 0.5326 |
| Tb927.5.2440 | 3052.8082 | 2781.4834 | 2530.1252 | 2360.1158 | 2515.6011 | 2398.4866 | 0.2021 | 1.2257 |
| Tb927.5.2500 | 1157.1128 | 992.0144 | 1148.5793 | 960.3504 | 950.2788 | 953.7035 | 0.2024 | 0.8972 |
| Tb927.5.2510 | 209.2651 | 93.6769 | 148.9902 | 579.3915 | 521.8854 | 625.5984 | -1.9351 | 14.0018 |
| Tb927.5.2540 | 179.7218 | 211.3735 | 146.2813 | 102.9941 | 98.1665 | 145.7287 | 0.6355 | 1.1862 |
| Tb927.5.2550 | 145.2546 | 64.8532 | 127.3189 | 65.6140 | 104.5106 | 118.1351 | 0.2250 | 0.1607 |
| Tb927.5.2560 | 160.0262 | 117.6966 | 132.7368 | 93.0526 | 127.5497 | 121.1531 | 0.2637 | 0.3017 |
| Tb927.5.2570 | 206.8031 | 163.3341 | 62.3050 | 94.2456 | 226.7180 | 117.2728 | -0.0168 | 0.0078 |
| Tb927.5.2580 | 635.1811 | 487.6003 | 444.2618 | 390.9004 | 437.7426 | 369.4954 | 0.3880 | 1.1644 |
| Tb927.5.2590 | 1162.0367 | 975.2006 | 1102.5278 | 940.8650 | 1083.1709 | 917.0557 | 0.1386 | 0.4056 |
| Tb927.5.2600 | 307.7428 | 314.6583 | 284.4359 | 294.2689 | 269.4571 | 261.7080 | 0.1368 | 0.2347 |
| Tb927.5.2620 | 86.1680 | 129.7065 | 59.5961 | 94.6432 | 109.8530 | 97.8710 | -0.1287 | 0.0904 |
| Tb927.5.2630 | 152.6404 | 129.7065 | 184.2061 | 145.1461 | 134.2277 | 134.9499 | 0.1679 | 0.1933 |
| Tb927.5.2640 | 283.1233 | 232.9913 | 316.9429 | 288.7016 | 384.6526 | 321.6378 | -0.2593 | 0.4687 |
| Tb927.5.2660 | 78.7821 | 55.2454 | 83.9763 | 51.2982 | 37.3968 | 68.1217 | 0.4751 | 0.4102 |
| Tb927.5.2670 | 76.3202 | 69.6572 | 94.8120 | 73.1696 | 102.1733 | 107.7875 | -0.2371 | 0.2016 |
| Tb927.5.2680 | 482.5407 | 259.4130 | 338.6142 | 216.7250 | 261.1096 | 231.9586 | 0.6058 | 1.4917 |
| Tb927.5.2690 | 1021.7060 | 1261.0352 | 1284.0250 | 1056.5843 | 1170.6527 | 1184.3686 | 0.0635 | 0.1412 |
| Tb927.5.2700 | 32.0052 | 26.4217 | 13.5446 | 51.2982 | 92.4902 | 45.2707 | -1.3866 | 1.4185 |
| Tb927.5.2730 | 7.3858 | 26.4217 | 5.4178 | 17.8947 | 14.3577 | 15.5214 | -0.2707 | 0.0753 |
| Tb927.5.2780 | 160.0262 | 283.4327 | 102.9387 | 151.9064 | 132.2243 | 179.3583 | 0.2424 | 0.2079 |
| Tb927.5.2790 | 182.1837 | 261.8149 | 268.1824 | 350.7367 | 280.8097 | 347.5068 | -0.4599 | 1.0738 |
| Tb927.5.2800 | 322.5144 | 213.7755 | 251.9290 | 248.9356 | 208.6874 | 188.8436 | 0.2858 | 0.4603 |
| Tb927.5.2810 | 2703.2124 | 2791.0913 | 2540.9608 | 2670.6888 | 2901.9231 | 2835.2414 | -0.0649 | 0.2580 |
| Tb927.5.2820 | 14.7717 | 24.0197 | 13.5446 | 0.7953 | 0.6678 | 5.1738 | 3.0061 | 1.6881 |
| Tb927.5.2830 | 14.7717 | 33.6276 | 54.1783 | 67.6023 | 34.3917 | 43.1150 | -0.5077 | 0.2839 |
| Tb927.5.2850 | 2516.1048 | 2125.7451 | 2031.6851 | 1819.2974 | 1621.4174 | 1703.9042 | 0.3760 | 2.8830 |
| Tb927.5.285b | 81.2441 | 28.8237 | 51.4694 | 33.8012 | 26.0442 | 36.6477 | 0.7442 | 0.5954 |
| Tb927.5.2880 | 76.3202 | 105.6868 | 97.5209 | 81.5204 | 57.7647 | 70.7086 | 0.4137 | 0.4477 |
| Tb927.5.2900 | 209.2651 | 184.9518 | 192.3329 | 124.8654 | 117.1988 | 139.6926 | 0.6207 | 1.6192 |
| Tb927.5.2910 | 41.8530 | 45.6375 | 10.8357 | 62.0351 | 51.4206 | 43.9773 | -0.6677 | 0.4512 |
| Tb927.5.293b | 260.9659 | 257.0110 | 197.7507 | 275.9765 | 277.4707 | 317.7574 | -0.2802 | 0.5452 |
| Tb927.5.2940 | 88.6299 | 81.6670 | 92.1031 | 115.3216 | 102.5072 | 118.9974 | -0.3608 | 0.4477 |
| Tb927.5.2950 | 44.3150 | 33.6276 | 29.7980 | 2.3860 | 7.0119 | 4.7426 | 2.9216 | 3.7983 |
| Tb927.5.2960 | 91.0919 | 50.4414 | 51.4694 | 52.4912 | 39.4002 | 43.9773 | 0.5091 | 0.4398 |
| Tb927.5.297b | 14.7717 | 14.4118 | 13.5446 | 9.9415 | 11.3526 | 4.7426 | 0.7108 | 0.2609 |
| Tb927.5.2990 | 1034.0157 | 1179.3682 | 999.5891 | 1054.5960 | 1101.5354 | 1208.0819 | -0.0651 | 0.1557 |
| Tb927.5.3010 | 315.1286 | 194.5597 | 167.9526 | 206.3859 | 188.3195 | 209.5388 | 0.1680 | 0.1858 |
| Tb927.5.3040 | 546.5511 | 538.0417 | 563.4540 | 558.7132 | 504.1887 | 469.0910 | 0.1048 | 0.2208 |
| Tb927.5.3050 | 118.1732 | 91.2749 | 157.1170 | 4.3743 | 16.6950 | 28.0247 | 2.9019 | 5.7522 |
| Tb927.5.3070 | 27.0814 | 33.6276 | 13.5446 | 9.1462 | 2.6712 | 3.0180 | 2.3321 | 1.6826 |
| Tb927.5.3090 | 571.1706 | 521.2279 | 647.4303 | 616.7716 | 713.2100 | 672.1626 | -0.2048 | 0.5815 |
| Tb927.5.309b | 270.8136 | 381.9135 | 325.0696 | 264.4443 | 257.1028 | 271.1933 | 0.3035 | 0.6805 |
| Tb927.5.310 | 7.3858 | 4.8039 | 5.4178 | 3.1813 | 1.3356 | 0.4311 | 1.8291 | 0.4639 |
| Tb927.5.3100 | 56.6247 | 45.6375 | 54.1783 | 110.1520 | 122.2073 | 123.3089 | -1.1866 | 2.6939 |
| Tb927.5.3120 | 317.5905 | 228.1873 | 284.4359 | 207.9765 | 219.7061 | 207.8142 | 0.3843 | 0.8992 |

| | | | | | | | | |
|---|---|---|---|---|---|---|---|---|
| Tb927.5.3170 | 34.4672 | 91.2749 | 105.6476 | 58.0585 | 100.8377 | 70.7086 | 0.0067 | 0.0030 |
| Tb927.5.3180 | 2.4619 | 43.2355 | 2.7089 | 31.0175 | 37.3968 | 43.9773 | -1.2000 | 0.5250 |
| Tb927.5.3190 | 17.2336 | 12.0099 | 27.0891 | 40.9590 | 63.4410 | 31.0428 | -1.2783 | 1.0450 |
| Tb927.5.320 | 39.3911 | 21.6177 | 56.8872 | 30.6199 | 31.3866 | 39.2346 | 0.2126 | 0.1012 |
| Tb927.5.3200 | 145.2546 | 81.6670 | 59.5961 | 91.0643 | 87.4817 | 130.6384 | -0.1051 | 0.0620 |
| Tb927.5.3210 | 29.5433 | 16.8138 | 32.5070 | 108.9590 | 79.4682 | 93.9907 | -1.8479 | 3.6541 |
| Tb927.5.3240 | 371.7533 | 362.6978 | 430.7172 | 309.3800 | 305.8522 | 298.3557 | 0.3490 | 1.0983 |
| Tb927.5.3280 | 2223.1337 | 2389.9620 | 2142.7506 | 1648.7010 | 1714.5755 | 1558.6067 | 0.4572 | 5.9946 |
| Tb927.5.3290 | 942.9238 | 1179.3682 | 975.2089 | 785.7774 | 853.1140 | 878.2523 | 0.3003 | 1.3479 |
| Tb927.5.330 | 2.4619 | 4.8039 | 5.4178 | 6.3626 | 4.3407 | 1.2934 | 0.0731 | 0.0106 |
| Tb927.5.3300 | 44.3150 | 2.4020 | 13.5446 | 32.2105 | 41.0697 | 36.2166 | -0.8606 | 0.3985 |
| Tb927.5.3310 | 792.7454 | 710.9837 | 904.7771 | 834.2920 | 953.2839 | 852.8144 | -0.1347 | 0.3504 |
| Tb927.5.3320 | 98.4777 | 139.3144 | 105.6476 | 129.6374 | 89.1512 | 110.8055 | 0.0622 | 0.0429 |
| Tb927.5.3340 | 73821.3338 | 90417.4276 | 75998.5675 | 9593.5627 | 11553.6008 | 11445.7351 | 2.8818 | 219.4608 |
| Tb927.5.3350 | 41.8530 | 36.0296 | 54.1783 | 180.1403 | 155.9312 | 135.8122 | -1.8442 | 6.0655 |
| Tb927.5.3410 | 7.3858 | 33.6276 | 24.3802 | 27.8362 | 15.3594 | 21.5575 | 0.0159 | 0.0047 |
| Tb927.5.3430 | 418.5302 | 533.2378 | 365.7033 | 387.3215 | 337.2388 | 403.5563 | 0.2268 | 0.4574 |
| Tb927.5.3450 | 29.5433 | 86.4710 | 16.2535 | 351.5320 | 309.5251 | 316.8951 | -2.8692 | 11.5896 |
| Tb927.5.3480 | 305.2808 | 302.6485 | 403.6281 | 407.2045 | 361.9474 | 415.6285 | -0.2307 | 0.4786 |
| Tb927.5.3490 | 622.8714 | 694.1699 | 674.5195 | 530.8769 | 615.7112 | 554.0276 | 0.2273 | 0.7496 |
| Tb927.5.3500 | 324.9764 | 288.2366 | 265.4735 | 324.8887 | 336.5710 | 317.3263 | -0.1544 | 0.2825 |
| Tb927.5.3510 | 1610.1101 | 1688.5862 | 1804.1364 | 2472.2561 | 2132.2841 | 2359.6831 | -0.4491 | 4.8232 |
| Tb927.5.3520 | 317.5905 | 132.1085 | 230.2576 | 245.7543 | 328.8913 | 284.9901 | -0.3396 | 0.4276 |
| Tb927.5.3530 | 56.6247 | 60.0493 | 83.9763 | 111.7426 | 75.4614 | 90.5415 | -0.4730 | 0.4901 |
| Tb927.5.3550 | 7.3858 | 21.6177 | 5.4178 | 13.9181 | 46.0782 | 45.7019 | -1.6052 | 0.9553 |
| Tb927.5.3560 | 258.5039 | 326.6682 | 319.6518 | 256.8888 | 278.8063 | 239.7193 | 0.2215 | 0.4202 |
| Tb927.5.3570 | 733.6587 | 766.2290 | 820.8008 | 691.5318 | 694.5116 | 748.9073 | 0.1197 | 0.3419 |
| Tb927.5.3580 | 160.0262 | 62.4513 | 121.9011 | 101.4035 | 94.8275 | 66.8282 | 0.3861 | 0.3406 |
| Tb927.5.3590 | 145.2546 | 76.8631 | 89.3941 | 169.4034 | 119.2022 | 155.2139 | -0.5089 | 0.6535 |
| Tb927.5.3620 | 423.4540 | 295.4425 | 509.2757 | 324.4911 | 435.4053 | 363.4593 | 0.1256 | 0.1573 |
| Tb927.5.3660 | 192.0315 | 141.7163 | 97.5209 | 143.5555 | 159.9380 | 160.8189 | -0.1024 | 0.0866 |
| Tb927.5.3670 | 36.9291 | 86.4710 | 5.4178 | 46.5263 | 46.7460 | 38.3723 | -0.0225 | 0.0068 |
| Tb927.5.3690 | 206.8031 | 160.9321 | 148.9902 | 200.8186 | 166.2821 | 210.8323 | -0.1589 | 0.1879 |
| Tb927.5.3700 | 68.9344 | 14.4118 | 54.1783 | 176.5613 | 95.8292 | 181.9452 | -1.7284 | 2.8315 |
| Tb927.5.3745 | 32.0052 | 52.8434 | 86.6852 | 79.9298 | 85.4783 | 84.9365 | -0.5537 | 0.5167 |
| Tb927.5.3780 | 152.6404 | 134.5104 | 67.7228 | 124.0701 | 93.4919 | 117.2728 | 0.0898 | 0.0598 |
| Tb927.5.3810 | 147.7165 | 232.9913 | 203.1685 | 299.0408 | 338.9083 | 231.9586 | -0.5759 | 1.2518 |
| Tb927.5.3820 | 147.7165 | 196.9617 | 102.9387 | 122.8771 | 118.2005 | 142.7106 | 0.2273 | 0.2350 |
| Tb927.5.3830 | 406.2204 | 417.9431 | 436.1351 | 348.3507 | 272.7961 | 326.8116 | 0.4112 | 1.3198 |
| Tb927.5.3840 | 347.1338 | 393.9234 | 476.7688 | 252.5145 | 386.3221 | 286.7147 | 0.3934 | 0.8311 |
| Tb927.5.3850 | 172.3359 | 170.5400 | 178.7883 | 242.5730 | 236.4011 | 198.7601 | -0.3787 | 0.7621 |
| Tb927.5.3860 | 88.6299 | 112.8927 | 83.9763 | 54.8772 | 58.0986 | 82.7808 | 0.5482 | 0.6489 |
| Tb927.5.3890 | 214.1890 | 206.5696 | 195.0418 | 154.6900 | 126.5480 | 199.1912 | 0.3604 | 0.5559 |
| Tb927.5.3895 | 625.3333 | 598.0910 | 899.3593 | 612.3974 | 580.9856 | 561.3571 | 0.2721 | 0.6948 |
| Tb927.5.3910 | 135.4068 | 64.8532 | 21.6713 | 74.3625 | 133.5599 | 114.2547 | -0.5326 | 0.3492 |
| Tb927.5.3920 | 1046.3254 | 1071.2795 | 1208.1754 | 848.2101 | 868.4734 | 876.9588 | 0.3575 | 2.4875 |
| Tb927.5.3940 | 465.3071 | 314.6583 | 341.3231 | 356.3039 | 373.9678 | 259.5522 | 0.1796 | 0.2519 |
| Tb927.5.3960 | 1807.0655 | 1727.0178 | 1552.2074 | 1347.6719 | 1213.0580 | 1402.9616 | 0.3610 | 2.6429 |
| Tb927.5.3970 | 9.8478 | 16.8138 | 78.5585 | 161.4502 | 215.0315 | 151.3336 | -2.3472 | 4.1043 |
| Tb927.5.3980 | 962.6194 | 958.3868 | 969.7910 | 714.5961 | 649.7690 | 738.5597 | 0.4596 | 3.5502 |
| Tb927.5.3990 | 44.3150 | 69.6572 | 43.3426 | 9.5439 | 1.0017 | 8.6230 | 3.0516 | 3.6152 |
| Tb927.5.4010 | 91.0919 | 122.5006 | 216.7131 | 156.2806 | 100.1699 | 144.4352 | 0.0981 | 0.0636 |
| Tb927.5.4020 | 280.6614 | 223.3834 | 257.3468 | 283.1344 | 250.0909 | 254.3784 | -0.0493 | 0.0572 |
| Tb927.5.4030 | 120.6352 | 168.1380 | 200.4596 | 176.9590 | 173.9618 | 151.7647 | -0.0426 | 0.0332 |
| Tb927.5.4040 | 182.1837 | 110.4907 | 40.6337 | 78.3391 | 59.7681 | 69.8463 | 0.6855 | 0.6059 |
| Tb927.5.4070 | 36.9291 | 33.6276 | 16.2535 | 48.1169 | 24.3747 | 29.3182 | -0.2218 | 0.0919 |
| Tb927.5.4090 | 2393.0077 | 1988.8327 | 2237.5625 | 2542.2444 | 2712.9359 | 2588.1926 | -0.2452 | 1.6737 |
| Tb927.5.4100 | 17.2336 | 9.6079 | 8.1267 | 43.7427 | 22.0374 | 43.5461 | -1.6370 | 1.2423 |
| Tb927.5.4110 | 137.8688 | 74.4611 | 138.1546 | 98.6198 | 92.1563 | 89.6792 | 0.3180 | 0.3302 |
| Tb927.5.4120 | 46.7769 | 4.8039 | 92.1031 | 27.8362 | 25.0425 | 51.3068 | 0.4578 | 0.1731 |
| Tb927.5.4130 | 184.6457 | 283.4327 | 195.0418 | 202.4093 | 117.5327 | 143.1418 | 0.5204 | 0.8164 |
| Tb927.5.4150 | 174.7979 | 170.5400 | 300.6894 | 240.9823 | 285.1504 | 263.4326 | -0.2949 | 0.4228 |
| Tb927.5.4170 | 27.0814 | 21.6177 | 16.2535 | 15.5088 | 10.6848 | 8.6230 | 0.9027 | 0.4786 |
| Tb927.5.4180 | 9.8478 | 14.4118 | 8.1267 | 13.1228 | 11.3526 | 15.0902 | -0.2811 | 0.0809 |
| Tb927.5.4190 | 4.9239 | 26.4217 | 18.9624 | 17.8947 | 11.3526 | 9.4853 | 0.3773 | 0.1153 |
| Tb927.5.4200 | 19.6955 | 16.8138 | 18.9624 | 12.7251 | 8.3475 | 11.6410 | 0.7636 | 0.3612 |
| Tb927.5.4210 | 19.6955 | 24.0197 | 13.5446 | 16.7017 | 8.6814 | 9.4853 | 0.7220 | 0.3212 |
| Tb927.5.4220 | 7.3858 | 16.8138 | 18.9624 | 13.1228 | 10.3509 | 10.3476 | 0.3477 | 0.1086 |
| Tb927.5.4230 | 19.6955 | 14.4118 | 18.9624 | 12.7251 | 11.6865 | 13.7968 | 0.4731 | 0.1927 |
| Tb927.5.4240 | 9.8478 | 28.8237 | 27.0891 | 17.4971 | 10.3509 | 10.7787 | 0.7664 | 0.3582 |

| | | | | | | | | |
|---|---|---|---|---|---|---|---|---|
| Tb927.5.4250 | 9.8478 | 21.6177 | 13.5446 | 9.5439 | 14.3577 | 10.7787 | 0.3774 | 0.1229 |
| Tb927.5.4260 | 7.3858 | 14.4118 | 10.8357 | 12.7251 | 9.0153 | 15.5214 | -0.1872 | 0.0474 |
| Tb927.5.4270 | 194.4934 | 132.1085 | 154.4081 | 81.5204 | 98.5004 | 131.5007 | 0.6277 | 1.0367 |
| Tb927.5.4280 | 278.1995 | 362.6978 | 463.2242 | 326.4794 | 276.1351 | 300.9426 | 0.2869 | 0.5322 |
| Tb927.5.4320 | 265.8897 | 264.2169 | 260.0557 | 396.4676 | 399.6781 | 452.2762 | -0.6592 | 3.1997 |
| Tb927.5.4330 | 595.7900 | 847.8961 | 723.2799 | 684.3739 | 627.3977 | 682.0791 | 0.1208 | 0.2505 |
| Tb927.5.4350 | 44.3150 | 57.6473 | 48.7604 | 123.6725 | 178.3025 | 109.5121 | -1.4489 | 3.3293 |
| Tb927.5.4360 | 177.2598 | 136.9124 | 159.8259 | 167.8128 | 199.6721 | 188.4125 | -0.2311 | 0.3250 |
| Tb927.5.4370 | 288.0472 | 105.6868 | 211.2953 | 159.4619 | 94.1597 | 121.1531 | 0.6906 | 0.9105 |
| Tb927.5.4380 | 145.2546 | 220.9814 | 184.2061 | 1094.3620 | 1146.9458 | 1077.4435 | -2.5909 | 56.5822 |
| Tb927.5.4410 | 86.1680 | 134.5104 | 43.3426 | 38.9707 | 28.7154 | 18.5394 | 1.6181 | 2.2875 |
| Tb927.5.4420 | 9.8478 | 33.6276 | 37.9248 | 132.8186 | 130.8887 | 107.7875 | -2.1986 | 5.2044 |
| Tb927.5.450 | 12.3097 | 7.2059 | 5.4178 | 21.8713 | 21.3696 | 6.8984 | -1.0043 | 0.3705 |
| Tb927.5.4500 | 83.7060 | 136.9124 | 121.9011 | 107.7660 | 122.5412 | 116.4105 | -0.0181 | 0.0128 |
| Tb927.5.4530 | 44.3150 | 108.0887 | 151.6992 | 44.1403 | 49.0833 | 44.8396 | 1.1348 | 1.5074 |
| Tb927.5.4560 | 14.7717 | 26.4217 | 21.6713 | 40.9590 | 33.0561 | 31.4739 | -0.7461 | 0.4888 |
| Tb927.5.460 | 24.6194 | 4.8039 | 13.5446 | 22.2690 | 15.0255 | 15.5214 | -0.2991 | 0.0914 |
| Tb927.5.4640 | 12.3097 | 36.0296 | 10.8357 | 25.8479 | 24.7086 | 33.1985 | -0.4895 | 0.2154 |
| Tb927.5.470 | 17.2336 | 33.6276 | 8.1267 | 16.3041 | 47.7477 | 25.0067 | -0.5860 | 0.2432 |
| Tb927.5.4730 | 73.8583 | 158.5301 | 102.9387 | 43.3450 | 40.7358 | 51.3068 | 1.3116 | 2.6303 |
| Tb927.5.480 | 110.7874 | 132.1085 | 165.2437 | 186.1052 | 139.2362 | 175.4780 | -0.2977 | 0.3820 |
| Tb927.5.500 | 66.4724 | 100.8828 | 89.3941 | 60.4444 | 80.4699 | 66.3971 | 0.3074 | 0.2813 |
| Tb927.5.510 | 27.0814 | 21.6177 | 16.2535 | 10.3392 | 20.3679 | 24.1444 | 0.2478 | 0.0872 |
| Tb927.5.520 | 1568.2571 | 1357.1141 | 1592.8411 | 1091.5784 | 1129.2491 | 1197.7343 | 0.4017 | 3.2878 |
| Tb927.5.5240 | 24.6194 | 16.8138 | 18.9624 | 12.3275 | 15.3594 | 15.0902 | 0.4975 | 0.2202 |
| Tb927.5.530 | 300.3569 | 360.2958 | 639.3036 | 393.6840 | 443.0850 | 413.0416 | 0.0533 | 0.0469 |
| Tb927.5.5410 | 24.6194 | 7.2059 | 13.5446 | 1.9883 | 4.0068 | 2.1557 | 2.4664 | 1.3910 |
| Tb927.5.550 | 846.9081 | 905.5434 | 777.4582 | 875.2510 | 899.8600 | 901.1032 | -0.0797 | 0.2097 |
| Tb927.5.5670 | 61.5486 | 38.4316 | 54.1783 | 24.6550 | 21.7035 | 16.8148 | 1.2841 | 1.5717 |
| Tb927.5.580 | 221.5748 | 122.5006 | 208.5863 | 175.7660 | 141.5735 | 165.9927 | 0.1915 | 0.2042 |
| Tb927.5.590 | 1462.3936 | 1931.1854 | 1833.9344 | 1444.7011 | 1538.2764 | 1431.8487 | 0.2434 | 1.0790 |
| Tb927.5.600 | 7.3858 | 12.0099 | 5.4178 | 14.7134 | 3.6729 | 10.3476 | -0.2006 | 0.0402 |
| Tb927.5.620 | 54.1627 | 57.6473 | 62.3050 | 23.0643 | 41.0697 | 32.3362 | 0.8487 | 0.8842 |
| Tb927.5.640 | 4.9239 | 4.8039 | 2.7089 | 1.9883 | 0.6678 | 1.7246 | 1.5202 | 0.3169 |
| Tb927.5.645 | 93.5538 | 79.2651 | 127.3189 | 47.3216 | 22.0374 | 33.6297 | 1.5429 | 2.8887 |
| Tb927.5.660 | 1629.8057 | 1354.7121 | 1240.6824 | 1434.7595 | 1360.3078 | 1286.9823 | 0.0506 | 0.1077 |
| Tb927.5.670 | 44.3150 | 88.8730 | 97.5209 | 93.0526 | 99.1682 | 88.3857 | -0.2862 | 0.2396 |
| Tb927.5.690 | 56.6247 | 64.8532 | 127.3189 | 73.5672 | 97.4987 | 81.4873 | -0.0297 | 0.0151 |
| Tb927.5.710 | 64.0105 | 93.6769 | 59.5961 | 39.7661 | 34.3917 | 41.8215 | 0.9104 | 1.2286 |
| Tb927.5.720 | 423.4540 | 386.7175 | 311.5250 | 368.6314 | 322.5472 | 360.8724 | 0.0952 | 0.1428 |
| Tb927.5.730 | 78.7821 | 146.5203 | 132.7368 | 147.5321 | 213.0281 | 163.8369 | -0.5521 | 0.8190 |
| Tb927.5.740 | 54.1627 | 45.6375 | 81.2674 | 40.9590 | 34.7256 | 57.3429 | 0.4417 | 0.3346 |
| Tb927.5.750 | 22.1575 | 24.0197 | 59.5961 | 8.3509 | 28.3815 | 16.8148 | 0.9712 | 0.5411 |
| Tb927.5.760 | 24.6194 | 45.6375 | 21.6713 | 75.5555 | 45.0765 | 59.9298 | -0.9654 | 0.9040 |
| Tb927.5.770 | 145.2546 | 110.4907 | 73.1407 | 67.2046 | 91.8224 | 98.7333 | 0.3555 | 0.3426 |
| Tb927.5.800 | 14.7717 | 2.4020 | 8.1267 | 120.0935 | 171.6245 | 132.3630 | -4.0732 | 10.4827 |
| Tb927.5.850 | 413.6063 | 345.8840 | 276.3092 | 320.9121 | 359.6101 | 360.4413 | -0.0048 | 0.0053 |
| Tb927.5.860 | 91.0919 | 91.2749 | 73.1407 | 129.2397 | 90.1529 | 92.2661 | -0.2837 | 0.2712 |
| Tb927.5.890 | 125.5590 | 91.2749 | 92.1031 | 99.4152 | 87.8156 | 88.3857 | 0.1660 | 0.1465 |
| Tb927.5.900 | 86.1680 | 84.0690 | 111.0655 | 94.6432 | 88.8173 | 92.6972 | 0.0233 | 0.0151 |
| Tb927.5.910 | 137.8688 | 79.2651 | 70.4318 | 102.9941 | 84.4766 | 94.8530 | 0.0300 | 0.0163 |
| Tb927.5.940 | 56.6247 | 72.0592 | 70.4318 | 65.2163 | 52.0884 | 31.4739 | 0.4186 | 0.3203 |
| Tb927.5.950 | 123.0971 | 72.0592 | 116.4833 | 108.5614 | 86.8139 | 93.5595 | 0.1068 | 0.0781 |
| Tb927.6.1000 | 135.4068 | 151.3242 | 162.5348 | 15.9064 | 15.6933 | 19.8329 | 3.1298 | 19.9721 |
| Tb927.6.1010 | 130.4829 | 189.7558 | 124.6100 | 16.3041 | 19.3662 | 31.0428 | 2.7439 | 11.4261 |
| Tb927.6.1020 | 96.0157 | 163.3341 | 92.1031 | 19.0877 | 19.7001 | 27.5936 | 2.4105 | 8.0029 |
| Tb927.6.1030 | 150.1785 | 151.3242 | 135.4457 | 19.8830 | 16.0272 | 26.3001 | 2.8199 | 14.9102 |
| Tb927.6.1040 | 125.5590 | 129.7065 | 127.3189 | 18.6900 | 22.3713 | 25.8690 | 2.5165 | 12.1318 |
| Tb927.6.1050 | 142.7926 | 172.9420 | 124.6100 | 21.0760 | 20.0340 | 30.1805 | 2.6337 | 12.8981 |
| Tb927.6.1060 | 118.1732 | 168.1380 | 140.8635 | 20.6784 | 12.6882 | 34.9231 | 2.6536 | 8.6143 |
| Tb927.6.1070 | 2486.5615 | 2217.0200 | 2378.4260 | 1879.7418 | 2050.4787 | 2090.2145 | 0.2341 | 1.6192 |
| Tb927.6.1080 | 150.1785 | 261.8149 | 111.0655 | 270.4092 | 267.4537 | 203.5027 | -0.4988 | 0.7027 |
| Tb927.6.1120 | 512.0840 | 497.2082 | 479.4777 | 391.2981 | 345.9202 | 458.3123 | 0.3179 | 0.9123 |
| Tb927.6.1130 | 137.8688 | 160.9321 | 143.5724 | 28.2339 | 21.3696 | 28.8870 | 2.4994 | 13.3748 |
| Tb927.6.1150 | 103.4016 | 69.6572 | 62.3050 | 7.5556 | 16.6950 | 6.8984 | 2.9069 | 6.6009 |
| Tb927.6.1160 | 86.1680 | 84.0690 | 67.7228 | 46.5263 | 54.4257 | 59.9298 | 0.5675 | 0.6712 |
| Tb927.6.1170 | 273.2756 | 305.0504 | 211.2953 | 177.7543 | 233.7299 | 169.8730 | 0.4430 | 0.8787 |
| Tb927.6.1180 | 265.8897 | 386.7175 | 238.3844 | 264.4443 | 210.0230 | 258.2588 | 0.2855 | 0.4580 |
| Tb927.6.1190 | 470.2309 | 288.2366 | 341.3231 | 576.2103 | 527.2278 | 568.2555 | -0.6037 | 2.2784 |
| Tb927.6.120 | 73.8583 | 108.0887 | 43.3426 | 88.6783 | 97.1648 | 74.5889 | -0.2028 | 0.1376 |

| | | | | | | | | |
|---|---|---|---|---|---|---|---|---|
| Tb927.6.1200 | 125.5590 | 168.1380 | 135.4457 | 16.3041 | 9.3492 | 10.3476 | 3.5801 | 19.6521 |
| Tb927.6.1220 | 86.1680 | 93.6769 | 70.4318 | 33.8012 | 69.7851 | 57.3429 | 0.6377 | 0.6505 |
| Tb927.6.1230 | 34.4672 | 33.6276 | 21.6713 | 7.9532 | 34.0578 | 3.0180 | 0.9905 | 0.3997 |
| Tb927.6.1240 | 71.3963 | 86.4710 | 21.6713 | 115.3216 | 73.4580 | 89.2480 | -0.6215 | 0.5127 |
| Tb927.6.1250 | 49.2388 | 45.6375 | 37.9248 | 40.5614 | 45.7443 | 45.7019 | 0.0112 | 0.0053 |
| Tb927.6.1260 | 7.3858 | 14.4118 | 10.8357 | 9.1462 | 10.0170 | 19.4017 | -0.2366 | 0.0615 |
| Tb927.6.1280 | 829.6745 | 963.1907 | 888.5236 | 919.3914 | 837.4207 | 926.9722 | -0.0006 | 0.0009 |
| Tb927.6.1290 | 132.9449 | 105.6868 | 67.7228 | 95.0409 | 101.8394 | 106.4940 | 0.0191 | 0.0123 |
| Tb927.6.130 | 59.0866 | 26.4217 | 16.2535 | 9.1462 | 27.7137 | 28.8870 | 0.6342 | 0.2883 |
| Tb927.6.1410 | 189.5695 | 88.8730 | 216.7131 | 131.6257 | 169.6211 | 143.1418 | 0.1516 | 0.1183 |
| Tb927.6.1430 | 192.0315 | 160.9321 | 268.1824 | 148.3274 | 173.2940 | 167.7173 | 0.3396 | 0.5192 |
| Tb927.6.1440 | 49.2388 | 69.6572 | 54.1783 | 87.4853 | 135.8972 | 97.0087 | -0.8877 | 1.3155 |
| Tb927.6.1450 | 196.9554 | 223.3834 | 284.4359 | 329.6607 | 370.6288 | 365.6151 | -0.6005 | 2.0287 |
| Tb927.6.1470 | 49.2388 | 2.4020 | 2.7089 | 104.5847 | 66.4461 | 63.3790 | -2.1003 | 1.5869 |
| Tb927.6.1510 | 110.7874 | 144.1183 | 151.6992 | 89.4736 | 97.4987 | 127.1892 | 0.3718 | 0.4708 |
| Tb927.6.1530 | 118.1732 | 136.9124 | 127.3189 | 268.8186 | 255.4333 | 267.7441 | -1.0498 | 4.8398 |
| Tb927.6.1540 | 152.6404 | 153.7262 | 135.4457 | 130.0350 | 117.5327 | 141.8483 | 0.1845 | 0.2181 |
| Tb927.6.1550 | 7.3858 | 28.8237 | 13.5446 | 91.4619 | 58.4325 | 54.3249 | -2.0288 | 2.5617 |
| Tb927.6.1570 | 694.2677 | 547.6496 | 552.6183 | 547.5787 | 598.6823 | 608.3524 | 0.0331 | 0.0502 |
| Tb927.6.1580 | 41.8530 | 31.2256 | 10.8357 | 4.7719 | 19.3662 | 14.6591 | 1.1163 | 0.5571 |
| Tb927.6.160 | 768.1259 | 1013.6321 | 991.4623 | 743.6254 | 739.9220 | 654.4855 | 0.3745 | 1.6349 |
| Tb927.6.1610 | 152.6404 | 163.3341 | 214.0042 | 117.3099 | 112.5242 | 132.7942 | 0.5451 | 1.0976 |
| Tb927.6.1620 | 61.5486 | 57.6473 | 151.6992 | 186.1052 | 112.1903 | 190.1371 | -0.8579 | 1.0738 |
| Tb927.6.1640 | 7.3858 | 12.0099 | 13.5446 | 40.5614 | 25.0425 | 9.9164 | -1.2019 | 0.5702 |
| Tb927.6.1650 | 14.7717 | 21.6177 | 21.6713 | 38.9707 | 38.3985 | 10.3476 | -0.5989 | 0.2548 |
| Tb927.6.1660 | 300.3569 | 184.9518 | 184.2061 | 250.5262 | 169.9550 | 311.2902 | -0.1261 | 0.1079 |
| Tb927.6.1680 | 302.8189 | 302.6485 | 238.3844 | 221.0993 | 204.6806 | 187.9813 | 0.4614 | 1.2263 |
| Tb927.6.1690 | 315.1286 | 444.3648 | 300.6894 | 495.8828 | 446.4240 | 465.6418 | -0.4064 | 1.1536 |
| Tb927.6.170 | 73.8583 | 105.6868 | 89.3941 | 162.2455 | 128.8853 | 72.8643 | -0.4369 | 0.4106 |
| Tb927.6.1700 | 39.3911 | 103.2848 | 200.4596 | 85.0994 | 96.8309 | 64.2413 | 0.4735 | 0.3288 |
| Tb927.6.1710 | 593.3280 | 341.0800 | 487.6044 | 416.7483 | 435.4053 | 391.0529 | 0.1928 | 0.3222 |
| Tb927.6.1720 | 376.6771 | 141.7163 | 127.3189 | 153.0993 | 177.3008 | 112.5301 | 0.5448 | 0.5487 |
| Tb927.6.1730 | 73.8583 | 105.6868 | 86.6852 | 51.2982 | 73.4580 | 95.7153 | 0.2737 | 0.2154 |
| Tb927.6.1740 | 64.0105 | 64.8532 | 135.4457 | 75.5555 | 80.8038 | 102.6137 | 0.0229 | 0.0123 |
| Tb927.6.1750 | 61.5486 | 172.9420 | 162.5348 | 115.7192 | 124.8785 | 96.1464 | 0.2356 | 0.1800 |
| Tb927.6.1760 | 88.6299 | 62.4513 | 27.0891 | 81.5204 | 73.1241 | 39.2346 | -0.1171 | 0.0519 |
| Tb927.6.1800 | 17.2336 | 2.4020 | 2.7089 | 51.6959 | 68.7834 | 75.4512 | -3.1188 | 4.0184 |
| Tb927.6.1810 | 118.1732 | 16.8138 | 54.1783 | 54.8772 | 66.7800 | 52.6003 | 0.1176 | 0.0444 |
| Tb927.6.1830 | 68.9344 | 110.4907 | 73.1407 | 108.1637 | 120.8717 | 111.2367 | -0.4268 | 0.5133 |
| Tb927.6.1850 | 268.3517 | 345.8840 | 406.3370 | 266.4326 | 364.9525 | 293.6130 | 0.1392 | 0.1859 |
| Tb927.6.1860 | 14.7717 | 110.4907 | 37.9248 | 62.8304 | 56.7630 | 52.6003 | -0.0729 | 0.0240 |
| Tb927.6.1870 | 64.0105 | 76.8631 | 56.8872 | 178.5496 | 243.0791 | 178.9272 | -1.5996 | 5.8441 |
| Tb927.6.1920 | 366.8294 | 321.8642 | 474.0599 | 687.9529 | 658.4504 | 763.1352 | -0.8627 | 5.6901 |
| Tb927.6.1940 | 487.4645 | 631.7186 | 642.0125 | 625.1225 | 655.4453 | 659.2281 | -0.1403 | 0.3251 |
| Tb927.6.1950 | 509.6220 | 703.7778 | 636.5947 | 703.8593 | 649.7690 | 618.2689 | -0.0921 | 0.1710 |
| Tb927.6.1960 | 162.4882 | 72.0592 | 86.6852 | 114.9239 | 115.8632 | 131.0696 | -0.1702 | 0.1277 |
| Tb927.6.1990 | 280.6614 | 245.0011 | 219.4220 | 314.1519 | 234.3977 | 279.8163 | -0.1506 | 0.2094 |
| Tb927.6.2000 | 125.5590 | 213.7755 | 270.8913 | 204.7952 | 217.0349 | 228.5094 | -0.0951 | 0.0835 |
| Tb927.6.2010 | 246.1942 | 446.7668 | 441.5529 | 284.3273 | 356.9389 | 286.7147 | 0.2884 | 0.4469 |
| Tb927.6.2030 | 56.6247 | 81.6670 | 35.2159 | 29.4269 | 17.0289 | 11.2099 | 1.5928 | 1.7737 |
| Tb927.6.2040 | 224.0367 | 120.0986 | 154.4081 | 168.6081 | 106.5140 | 144.4352 | 0.2498 | 0.2464 |
| Tb927.6.2050 | 137.8688 | 206.5696 | 203.1685 | 172.1871 | 194.9975 | 173.3222 | 0.0172 | 0.0143 |
| Tb927.6.2060 | 465.3071 | 314.6583 | 319.6518 | 305.8010 | 240.0740 | 275.0736 | 0.4231 | 0.9781 |
| Tb927.6.2090 | 406.2204 | 456.3747 | 414.4638 | 430.6665 | 412.7002 | 353.5429 | 0.0936 | 0.1579 |
| Tb927.6.2120 | 44.3150 | 7.2059 | 10.8357 | 154.2923 | 176.9669 | 191.4305 | -3.0596 | 8.5612 |
| Tb927.6.2130 | 88.6299 | 69.6572 | 138.1546 | 141.9648 | 147.5837 | 143.1418 | -0.5531 | 0.8083 |
| Tb927.6.2140 | 83.7060 | 62.4513 | 35.2159 | 139.9765 | 84.1427 | 138.3991 | -0.9917 | 1.3880 |
| Tb927.6.2160 | 1459.9317 | 1602.1152 | 1368.0013 | 1415.6718 | 1448.1234 | 1473.6702 | 0.0316 | 0.0787 |
| Tb927.6.2170 | 27.0814 | 4.8039 | 10.8357 | 44.1403 | 27.0459 | 49.1511 | -1.4914 | 1.0625 |
| Tb927.6.220 | 12.3097 | 2.4020 | 46.0515 | 31.0175 | 34.0578 | 11.6410 | -0.3530 | 0.0982 |
| Tb927.6.2200 | 39.3911 | 28.8237 | 48.7604 | 29.4269 | 34.3917 | 50.0134 | 0.0359 | 0.0143 |
| Tb927.6.2210 | 66.4724 | 84.0690 | 54.1783 | 88.2807 | 94.1597 | 81.4873 | -0.3624 | 0.3609 |
| Tb927.6.2240 | 312.6666 | 429.9530 | 476.7688 | 529.6840 | 514.5396 | 475.9894 | -0.3202 | 0.8251 |
| Tb927.6.2270 | 19.6955 | 9.6079 | 13.5446 | 26.6433 | 20.0340 | 24.1444 | -0.7247 | 0.3575 |
| Tb927.6.2290 | 14.7717 | 9.6079 | 40.6337 | 19.4854 | 24.3747 | 23.2821 | -0.0615 | 0.0168 |
| Tb927.6.2330 | 44.3150 | 31.2256 | 10.8357 | 26.2456 | 25.7103 | 26.7313 | 0.1437 | 0.0520 |
| Tb927.6.2350 | 24.6194 | 19.2158 | 24.3802 | 19.0877 | 21.7035 | 23.2821 | 0.0886 | 0.0290 |
| Tb927.6.2380 | 123.0971 | 204.1676 | 354.8677 | 142.3625 | 148.9193 | 131.0696 | 0.6875 | 1.0143 |
| Tb927.6.2390 | 120.6352 | 81.6670 | 78.5585 | 95.8362 | 67.4478 | 50.4445 | 0.3951 | 0.3484 |
| Tb927.6.2400 | 51.7008 | 38.4316 | 46.0515 | 37.7778 | 24.3747 | 35.3543 | 0.4834 | 0.3452 |

| | | | | | | | | |
|---|---|---|---|---|---|---|---|---|
| Tb927.6.2410 | 49.2388 | 52.8434 | 70.4318 | 67.6023 | 54.4257 | 47.4265 | 0.0216 | 0.0112 |
| Tb927.6.2420 | 420.9921 | 413.1392 | 287.1448 | 242.1753 | 226.0502 | 296.6311 | 0.5552 | 1.5610 |
| Tb927.6.2430 | 440.6876 | 216.1775 | 246.5111 | 259.6724 | 273.1300 | 222.0422 | 0.2596 | 0.3230 |
| Tb927.6.2440 | 155.1024 | 187.3538 | 108.3565 | 124.8654 | 69.1173 | 98.3022 | 0.6297 | 0.8773 |
| Tb927.6.2470 | 1656.8870 | 1592.5074 | 1739.1224 | 1236.3269 | 1195.0274 | 1323.6300 | 0.4095 | 4.1525 |
| Tb927.6.2480 | 334.8241 | 379.5116 | 403.6281 | 392.8887 | 356.2711 | 389.7595 | -0.0276 | 0.0348 |
| Tb927.6.2490 | 164.9501 | 146.5203 | 208.5863 | 135.6023 | 196.3331 | 165.9927 | 0.0588 | 0.0483 |
| Tb927.6.250 | 2.4619 | 2.4020 | 2.7089 | 15.5088 | 6.6780 | 9.4853 | -2.0653 | 0.6556 |
| Tb927.6.2500 | 41.8530 | 40.8335 | 35.2159 | 36.5848 | 26.3781 | 38.3723 | 0.2223 | 0.1168 |
| Tb927.6.2540 | 179.7218 | 172.9420 | 92.1031 | 312.9589 | 277.1368 | 259.1211 | -0.9271 | 2.6950 |
| Tb927.6.2600 | 29.5433 | 91.2749 | 43.3426 | 42.9473 | 24.7086 | 91.8349 | 0.0470 | 0.0151 |
| Tb927.6.2610 | 128.0210 | 38.4316 | 113.7744 | 211.5555 | 183.6449 | 160.3877 | -0.9918 | 1.5757 |
| Tb927.6.2630 | 258.5039 | 129.7065 | 135.4457 | 124.0701 | 145.5803 | 150.9024 | 0.3179 | 0.3505 |
| Tb927.6.2640 | 256.0420 | 290.6386 | 92.1031 | 227.0642 | 274.7995 | 237.9947 | -0.2077 | 0.1745 |
| Tb927.6.2650 | 2.4619 | 12.0099 | 10.8357 | 11.9298 | 21.0357 | 14.2279 | -0.9043 | 0.3308 |
| Tb927.6.2660 | 34.4672 | 48.0394 | 67.7228 | 38.1754 | 29.7171 | 9.9164 | 0.9436 | 0.6448 |
| Tb927.6.2720 | 179.7218 | 144.1183 | 102.9387 | 95.0409 | 102.8411 | 74.5889 | 0.6493 | 1.0481 |
| Tb927.6.2750 | 2095.1127 | 2147.3629 | 2367.5904 | 1749.7068 | 1736.6128 | 1827.2131 | 0.3143 | 2.9877 |
| Tb927.6.2780 | 226.4987 | 139.3144 | 211.2953 | 287.1110 | 288.8233 | 302.6672 | -0.6088 | 1.6533 |
| Tb927.6.2790 | 61.5486 | 52.8434 | 10.8357 | 21.0760 | 18.3645 | 36.2166 | 0.7366 | 0.4002 |
| Tb927.6.2800 | 349.5958 | 444.3648 | 463.2242 | 346.3624 | 390.9967 | 378.5496 | 0.1706 | 0.3408 |
| Tb927.6.2810 | 174.7979 | 132.1085 | 170.6615 | 180.5379 | 185.6483 | 149.1778 | -0.1124 | 0.1149 |
| Tb927.6.2820 | 98.4777 | 84.0690 | 75.8496 | 155.8830 | 170.6228 | 188.8436 | -0.9934 | 2.7430 |
| Tb927.6.2830 | 1122.6456 | 1150.5445 | 1042.9317 | 928.5376 | 812.0443 | 967.5003 | 0.2935 | 1.4492 |
| Tb927.6.2850 | 100.9396 | 91.2749 | 51.4694 | 35.3918 | 25.3764 | 53.0314 | 1.1058 | 1.3605 |
| Tb927.6.2890 | 81.2441 | 55.2454 | 8.1267 | 59.6491 | 47.7477 | 73.7266 | -0.3160 | 0.1393 |
| Tb927.6.2920 | 56.6247 | 105.6868 | 94.8120 | 95.0409 | 88.1495 | 103.0448 | -0.1549 | 0.1154 |
| Tb927.6.2940 | 2134.5038 | 2699.8164 | 1573.8787 | 2434.8760 | 2238.1303 | 2089.7833 | -0.0767 | 0.1268 |
| Tb927.6.2950 | 49.2388 | 36.0296 | 54.1783 | 212.7484 | 169.9550 | 113.8236 | -1.8372 | 5.0024 |
| Tb927.6.3000 | 342.2100 | 396.3254 | 227.5487 | 374.1987 | 439.0782 | 435.8925 | -0.3670 | 0.7764 |
| Tb927.6.3020 | 588.4042 | 653.3364 | 728.6977 | 761.1224 | 770.9746 | 696.7382 | -0.1796 | 0.5274 |
| Tb927.6.3030 | 1048.7873 | 1054.4657 | 975.2089 | 976.2568 | 1102.2032 | 931.2837 | 0.0327 | 0.0645 |
| Tb927.6.3040 | 376.6771 | 377.1096 | 452.3885 | 290.2923 | 206.0162 | 252.6538 | 0.6870 | 2.6287 |
| Tb927.6.3060 | 204.3412 | 172.9420 | 184.2061 | 169.8011 | 109.8530 | 164.6992 | 0.3391 | 0.4726 |
| Tb927.6.3110 | 349.5958 | 432.3549 | 460.5153 | 570.6430 | 433.4019 | 416.0596 | -0.1938 | 0.3465 |
| Tb927.6.3120 | 174.7979 | 264.2169 | 208.5863 | 471.6255 | 408.0256 | 314.7394 | -0.8823 | 3.0956 |
| Tb927.6.3140 | 32.0052 | 2.4020 | 13.5446 | 64.8187 | 89.8190 | 100.8891 | -2.4152 | 3.3551 |
| Tb927.6.3160 | 125.5590 | 151.3242 | 81.2674 | 69.9883 | 92.4902 | 95.7153 | 0.4766 | 0.5680 |
| Tb927.6.3190 | 467.7690 | 355.4918 | 428.0083 | 370.2220 | 467.7936 | 461.7615 | -0.0558 | 0.0728 |
| Tb927.6.3200 | 425.9160 | 391.5214 | 514.6936 | 254.1051 | 344.5846 | 275.5048 | 0.6049 | 2.1660 |
| Tb927.6.3220 | 56.6247 | 36.0296 | 56.8872 | 46.5263 | 72.7902 | 73.7266 | -0.3720 | 0.2734 |
| Tb927.6.3230 | 147.7165 | 136.9124 | 83.9763 | 210.7601 | 153.2600 | 216.8684 | -0.6504 | 1.1569 |
| Tb927.6.3240 | 39.3911 | 4.8039 | 16.2535 | 108.1637 | 90.8207 | 77.6070 | -2.1942 | 3.2542 |
| Tb927.6.3290 | 228.9606 | 96.0789 | 116.4833 | 118.1052 | 209.0213 | 237.9947 | -0.3551 | 0.3123 |
| Tb927.6.330 | 7.3858 | 7.2059 | 2.7089 | 3.1813 | 1.3356 | 1.2934 | 1.5844 | 0.4016 |
| Tb927.6.3320 | 113.2493 | 60.0493 | 73.1407 | 107.7660 | 93.1580 | 60.7921 | -0.0871 | 0.0483 |
| Tb927.6.3330 | 273.2756 | 391.5214 | 381.9568 | 448.1635 | 488.4954 | 503.1519 | -0.4608 | 1.5182 |
| Tb927.6.3340 | 32.0052 | 21.6177 | 48.7604 | 13.9181 | 11.3526 | 6.0361 | 1.7005 | 1.4958 |
| Tb927.6.3410 | 140.3307 | 281.0307 | 284.4359 | 438.2220 | 464.7885 | 469.5222 | -0.9614 | 3.4909 |
| Tb927.6.3420 | 731.1968 | 715.7876 | 769.3314 | 693.5201 | 775.3153 | 788.1419 | -0.0269 | 0.0477 |
| Tb927.6.3460 | 7.3858 | 43.2355 | 24.3802 | 22.6667 | 18.3645 | 24.5755 | 0.1968 | 0.0643 |
| Tb927.6.3490 | 27.0814 | 2.4020 | 8.1267 | 143.5555 | 130.5548 | 111.2367 | -3.3530 | 7.8380 |
| Tb927.6.350 | 88.6299 | 132.1085 | 65.0139 | 551.9530 | 473.8038 | 573.8605 | -2.4751 | 23.0357 |
| Tb927.6.3510 | 7.3858 | 4.8039 | 8.1267 | 366.2454 | 261.1096 | 281.5409 | -5.4945 | 19.6558 |
| Tb927.6.3520 | 36.9291 | 64.8532 | 86.6852 | 48.1169 | 48.7494 | 62.0856 | 0.2417 | 0.1531 |
| Tb927.6.3530 | 145.2546 | 134.5104 | 78.5585 | 128.8420 | 165.6143 | 169.0107 | -0.3661 | 0.4442 |
| Tb927.6.3560 | 34.4672 | 31.2256 | 16.2535 | 8.3509 | 0.3339 | 6.0361 | 2.4903 | 1.4798 |
| Tb927.6.3570 | 585.9422 | 670.1502 | 736.8245 | 818.3856 | 822.0613 | 770.8959 | -0.2766 | 1.1046 |
| Tb927.6.3580 | 654.8766 | 735.0034 | 631.1768 | 559.5085 | 524.5566 | 503.5830 | 0.3493 | 1.5757 |
| Tb927.6.3590 | 61.5486 | 139.3144 | 138.1546 | 50.9006 | 54.7596 | 71.1397 | 0.9387 | 1.3544 |
| Tb927.6.3600 | 583.4803 | 477.9924 | 728.6977 | 410.3858 | 426.3900 | 357.4232 | 0.5813 | 2.3305 |
| Tb927.6.3620 | 305.2808 | 336.2761 | 493.0223 | 238.5964 | 262.4452 | 269.0375 | 0.5559 | 1.5667 |
| Tb927.6.3630 | 659.8005 | 581.2772 | 658.2660 | 613.1927 | 572.3043 | 605.7655 | 0.0839 | 0.1882 |
| Tb927.6.3640 | 4.9239 | 12.0099 | 2.7089 | 6.7602 | 10.0170 | 5.6049 | -0.1773 | 0.0314 |
| Tb927.6.3660 | 32.0052 | 21.6177 | 54.1783 | 19.4854 | 34.7256 | 24.1444 | 0.4501 | 0.2378 |
| Tb927.6.3690 | 39.3911 | 12.0099 | 37.9248 | 99.0175 | 96.8309 | 71.5709 | -1.5911 | 2.4113 |
| Tb927.6.370 | 19.6955 | 14.4118 | 18.9624 | 15.9064 | 16.6950 | 17.2460 | 0.0883 | 0.0257 |
| Tb927.6.3700 | 108.3255 | 67.2552 | 65.0139 | 161.4502 | 152.5922 | 135.3811 | -0.8991 | 1.8462 |
| Tb927.6.3720 | 445.6115 | 396.3254 | 311.5250 | 327.2747 | 307.5217 | 343.1953 | 0.2409 | 0.5076 |
| Tb927.6.3730 | 280.6614 | 201.7656 | 276.3092 | 203.9999 | 234.3977 | 265.5883 | 0.1066 | 0.1241 |

| | | | | | | | | |
|---|---|---|---|---|---|---|---|---|
| Tb927.6.3740 | 81.2441 | 93.6769 | 116.4833 | 111.3450 | 78.1326 | 110.3744 | -0.0429 | 0.0259 |
| Tb927.6.3760 | 514.5459 | 574.0713 | 509.2757 | 416.3507 | 424.3866 | 573.8605 | 0.1771 | 0.3409 |
| Tb927.6.3770 | 132.9449 | 218.5794 | 251.9290 | 145.9415 | 172.9601 | 168.5796 | 0.3052 | 0.4003 |
| Tb927.6.3780 | 342.2100 | 506.8161 | 390.0835 | 321.3098 | 382.3153 | 368.2020 | 0.2102 | 0.3911 |
| Tb927.6.3790 | 160.0262 | 103.2848 | 165.2437 | 135.2046 | 108.1835 | 140.1237 | 0.1583 | 0.1483 |
| Tb927.6.380 | 29.5433 | 9.6079 | 21.6713 | 11.1345 | 19.3662 | 21.9886 | 0.2098 | 0.0665 |
| Tb927.6.3800 | 68.9344 | 84.0690 | 94.8120 | 96.6315 | 84.8105 | 109.9432 | -0.2350 | 0.2154 |
| Tb927.6.3820 | 189.5695 | 290.6386 | 262.7646 | 248.9356 | 170.9567 | 161.2500 | 0.3544 | 0.5161 |
| Tb927.6.3840 | 39.3911 | 26.4217 | 37.9248 | 51.6959 | 36.3951 | 49.5822 | -0.4098 | 0.2683 |
| Tb927.6.3850 | 317.5905 | 242.5992 | 308.8161 | 225.8712 | 245.7503 | 190.5682 | 0.3898 | 0.8657 |
| Tb927.6.3860 | 268.3517 | 285.8347 | 314.2340 | 165.0292 | 143.9108 | 158.2320 | 0.8939 | 4.3883 |
| Tb927.6.3870 | 17.2336 | 19.2158 | 59.5961 | 122.0818 | 120.5378 | 132.3630 | -1.9847 | 4.0518 |
| Tb927.6.3890 | 162.4882 | 377.1096 | 270.8913 | 220.3040 | 271.4605 | 268.1752 | 0.0935 | 0.0801 |
| Tb927.6.3910 | 98.4777 | 124.9025 | 97.5209 | 148.7251 | 151.5905 | 97.4399 | -0.3091 | 0.3301 |
| Tb927.6.3920 | 73.8583 | 115.2947 | 65.0139 | 78.7368 | 67.7817 | 62.5167 | 0.2863 | 0.2420 |
| Tb927.6.3930 | 56.6247 | 132.1085 | 83.9763 | 81.5204 | 86.1461 | 98.3022 | 0.0389 | 0.0207 |
| Tb927.6.3980 | 305.2808 | 420.3451 | 330.4874 | 452.1401 | 483.1530 | 485.9059 | -0.4268 | 1.4371 |
| Tb927.6.3990 | 39.3911 | 62.4513 | 46.0515 | 97.4269 | 92.8241 | 88.8169 | -0.9134 | 1.3995 |
| Tb927.6.400 | 113.2493 | 103.2848 | 86.6852 | 161.0526 | 119.8700 | 123.3089 | -0.4121 | 0.5441 |
| Tb927.6.4000 | 32.0052 | 67.2552 | 116.4833 | 68.0000 | 75.4614 | 75.8824 | -0.0310 | 0.0143 |
| Tb927.6.4010 | 192.0315 | 276.2268 | 235.6755 | 238.5964 | 194.9975 | 269.8998 | 0.0024 | 0.0023 |
| Tb927.6.4030 | 428.3779 | 427.5510 | 238.3844 | 420.3273 | 413.0341 | 374.2381 | -0.1387 | 0.1795 |
| Tb927.6.4040 | 201.8793 | 261.8149 | 419.8816 | 242.9706 | 237.7367 | 277.2294 | 0.2179 | 0.2620 |
| Tb927.6.4070 | 113.2493 | 182.5499 | 148.9902 | 279.1578 | 205.3484 | 231.0963 | -0.6848 | 1.5734 |
| Tb927.6.410 | 322.5144 | 314.6583 | 143.5724 | 268.0233 | 201.6755 | 253.9473 | 0.1138 | 0.0970 |
| Tb927.6.4130 | 142.7926 | 86.4710 | 170.6615 | 183.7192 | 198.0026 | 174.1845 | -0.4807 | 0.7482 |
| Tb927.6.4140 | 54.1627 | 88.8730 | 10.8357 | 112.1403 | 126.8819 | 110.3744 | -1.1721 | 1.2517 |
| Tb927.6.4170 | 770.5879 | 574.0713 | 663.6838 | 759.9295 | 600.0179 | 633.7903 | 0.0105 | 0.0134 |
| Tb927.6.4190 | 135.4068 | 139.3144 | 170.6615 | 153.0993 | 190.9907 | 185.3944 | -0.2525 | 0.3453 |
| Tb927.6.4200 | 608.0997 | 538.0417 | 468.6420 | 361.0759 | 428.0595 | 431.5810 | 0.4050 | 1.4228 |
| Tb927.6.4220 | 204.3412 | 156.1282 | 148.9902 | 301.8244 | 281.4775 | 246.1866 | -0.7018 | 2.1456 |
| Tb927.6.4230 | 91.0919 | 72.0592 | 67.7228 | 22.2690 | 12.3543 | 10.7787 | 2.3478 | 5.2742 |
| Tb927.6.4240 | 83.7060 | 117.6966 | 268.1824 | 63.6257 | 73.4580 | 103.9071 | 0.9585 | 1.2094 |
| Tb927.6.4260 | 243.7323 | 331.4721 | 200.4596 | 250.1285 | 197.0009 | 210.8323 | 0.2410 | 0.3442 |
| Tb927.6.4270 | 132.9449 | 62.4513 | 113.7744 | 70.3859 | 84.1427 | 96.1464 | 0.3005 | 0.2609 |
| Tb927.6.4280 | 12.3097 | 19.2158 | 27.0891 | 33.4035 | 24.7086 | 43.5461 | -0.7999 | 0.4843 |
| Tb927.6.430 | 398.8346 | 415.5411 | 354.8677 | 329.6607 | 258.7723 | 320.7755 | 0.3651 | 0.9893 |
| Tb927.6.4300 | 4.9239 | 16.8138 | 32.5070 | 37.3801 | 25.3764 | 34.9231 | -0.8613 | 0.4580 |
| Tb927.6.4310 | 86.1680 | 117.6966 | 92.1031 | 109.3567 | 54.4257 | 109.5121 | 0.1182 | 0.0719 |
| Tb927.6.4320 | 32.0052 | 28.8237 | 40.6337 | 26.6433 | 26.0442 | 20.2640 | 0.4709 | 0.2839 |
| Tb927.6.4340 | 32.0052 | 48.0394 | 40.6337 | 82.3158 | 89.1512 | 54.7560 | -0.9072 | 1.0450 |
| Tb927.6.4350 | 263.4278 | 266.6189 | 208.5863 | 230.6432 | 202.3433 | 168.1484 | 0.2988 | 0.5042 |
| Tb927.6.4370 | 194.4934 | 192.1578 | 154.4081 | 174.1754 | 143.2430 | 130.2073 | 0.2755 | 0.3879 |
| Tb927.6.4380 | 44.3150 | 81.6670 | 43.3426 | 64.0234 | 96.4970 | 72.8643 | -0.4588 | 0.3858 |
| Tb927.6.4400 | 41.8530 | 45.6375 | 35.2159 | 4.7719 | 9.0153 | 1.7246 | 2.9669 | 3.7182 |
| Tb927.6.4430 | 96.0157 | 144.1183 | 108.3565 | 71.1813 | 94.1597 | 121.5843 | 0.2827 | 0.2620 |
| Tb927.6.4440 | 32.0052 | 43.2355 | 51.4694 | 259.2747 | 143.2430 | 223.3356 | -2.3083 | 8.3451 |
| Tb927.6.4450 | 32.0052 | 45.6375 | 37.9248 | 3.5789 | 8.0136 | 3.8803 | 2.8880 | 4.0889 |
| Tb927.6.4470 | 201.8793 | 136.9124 | 108.3565 | 245.3566 | 219.0383 | 236.2701 | -0.6440 | 1.3960 |
| Tb927.6.450 | 27.0814 | 7.2059 | 27.0891 | 80.7251 | 130.2209 | 44.8396 | -2.0698 | 2.5548 |
| Tb927.6.4500 | 263.4278 | 353.0899 | 292.5627 | 142.7602 | 144.2447 | 166.8550 | 1.0038 | 4.9477 |
| Tb927.6.4510 | 413.6063 | 465.9825 | 341.3231 | 326.0817 | 370.2949 | 338.4526 | 0.2406 | 0.5378 |
| Tb927.6.4520 | 68.9344 | 88.8730 | 143.5724 | 573.0290 | 648.0995 | 620.8558 | -2.6226 | 28.2742 |
| Tb927.6.4540 | 1016.7821 | 1222.6037 | 1338.2033 | 908.6545 | 989.3451 | 817.4601 | 0.3964 | 1.9775 |
| Tb927.6.4550 | 113.2493 | 79.2651 | 51.4694 | 118.5029 | 140.5718 | 81.4873 | -0.4778 | 0.4625 |
| Tb927.6.4560 | 216.6509 | 235.3932 | 205.8774 | 231.0408 | 201.0077 | 226.3537 | 0.0009 | 0.0009 |
| Tb927.6.4580 | 283.1233 | 156.1282 | 200.4596 | 99.0175 | 110.1869 | 169.4419 | 0.7577 | 1.3498 |
| Tb927.6.4590 | 246.1942 | 252.2070 | 279.0181 | 218.7133 | 186.6500 | 203.9339 | 0.3509 | 0.8012 |
| Tb927.6.460 | 46.7769 | 103.2848 | 29.7980 | 41.7544 | 61.7715 | 55.6183 | 0.1832 | 0.0894 |
| Tb927.6.4600 | 46.7769 | 81.6670 | 75.8496 | 74.3625 | 96.1631 | 74.1578 | -0.2624 | 0.2076 |
| Tb927.6.4620 | 108.3255 | 112.8927 | 127.3189 | 93.0526 | 52.4223 | 113.8236 | 0.4281 | 0.4214 |
| Tb927.6.4630 | 125.5590 | 105.6868 | 73.1407 | 124.4678 | 144.2447 | 137.1057 | -0.4105 | 0.5370 |
| Tb927.6.4640 | 83.7060 | 55.2454 | 100.2298 | 62.4327 | 47.0799 | 56.4806 | 0.5235 | 0.5334 |
| Tb927.6.4650 | 829.6745 | 598.0910 | 712.4442 | 519.3448 | 670.1369 | 623.0115 | 0.2392 | 0.5867 |
| Tb927.6.4660 | 7.3858 | 19.2158 | 56.8872 | 49.3099 | 23.0391 | 39.2346 | -0.4301 | 0.1697 |
| Tb927.6.4670 | 2.4619 | 26.4217 | 2.7089 | 2.7836 | 1.6695 | 0.4311 | 2.6970 | 0.9157 |
| Tb927.6.4680 | 814.9028 | 835.8862 | 1086.2743 | 1192.5842 | 1302.8770 | 1319.3185 | -0.4812 | 2.9804 |
| Tb927.6.4700 | 155.1024 | 177.7459 | 162.5348 | 182.1286 | 196.3331 | 283.2655 | -0.4163 | 0.6720 |
| Tb927.6.4710 | 184.6457 | 201.7656 | 232.9666 | 261.6607 | 339.5761 | 249.2046 | -0.4603 | 1.0157 |
| Tb927.6.4740 | 2.4619 | 4.8039 | 2.7089 | 12.7251 | 11.3526 | 7.3295 | -1.6482 | 0.5247 |

| | | | | | | | | |
| --- | --- | --- | --- | --- | --- | --- | --- | --- |
| Tb927.6.4750 | 51.7008 | 19.2158 | 59.5961 | 76.3508 | 103.5089 | 75.0201 | -0.9748 | 1.0873 |
| Tb927.6.4760 | 324.9764 | 266.6189 | 295.2716 | 197.6373 | 235.3994 | 289.3016 | 0.2964 | 0.5269 |
| Tb927.6.4770 | 110.7874 | 33.6276 | 54.1783 | 170.9941 | 189.3212 | 156.9385 | -1.3805 | 2.7771 |
| Tb927.6.4780 | 834.5984 | 1023.2400 | 807.2562 | 1010.8533 | 1174.3256 | 1012.7710 | -0.2620 | 0.9710 |
| Tb927.6.480 | 24.6194 | 14.4118 | 35.2159 | 81.5204 | 139.5701 | 52.6003 | -1.8938 | 2.6001 |
| Tb927.6.4810 | 59.0866 | 108.0887 | 46.0515 | 83.9064 | 81.8055 | 58.6364 | -0.0681 | 0.0332 |
| Tb927.6.4820 | 19.6955 | 139.3144 | 92.1031 | 82.3158 | 79.8021 | 48.7199 | 0.2519 | 0.1154 |
| Tb927.6.4840 | 7.3858 | 7.2059 | 13.5446 | 13.1228 | 20.0340 | 14.2279 | -0.7641 | 0.2896 |
| Tb927.6.4850 | 2.4619 | 12.0099 | 21.6713 | 9.9415 | 20.3679 | 12.0722 | -0.2442 | 0.0608 |
| Tb927.6.4860 | 4.9239 | 9.6079 | 2.7089 | 11.5322 | 22.0374 | 18.5394 | -1.5801 | 0.6953 |
| Tb927.6.4870 | 2.4619 | 9.6079 | 10.8357 | 10.7368 | 17.6967 | 14.2279 | -0.9057 | 0.3187 |
| Tb927.6.4880 | 14.7717 | 4.8039 | 8.1267 | 13.1228 | 17.3628 | 13.3656 | -0.6639 | 0.2283 |
| Tb927.6.4890 | 9.8478 | 7.2059 | 8.1267 | 12.3275 | 21.0357 | 14.2279 | -0.9205 | 0.3658 |
| Tb927.6.490 | 49.2388 | 62.4513 | 27.0891 | 49.3099 | 64.4427 | 59.4987 | -0.3126 | 0.2051 |
| Tb927.6.4900 | 7.3858 | 9.6079 | 5.4178 | 10.3392 | 19.3662 | 18.9706 | -1.1119 | 0.4540 |
| Tb927.6.4910 | 2.4619 | 2.4020 | 18.9624 | 12.3275 | 17.3628 | 17.6771 | -1.0201 | 0.3448 |
| Tb927.6.4920 | 2.4619 | 12.0099 | 16.2535 | 7.9532 | 17.3628 | 16.3837 | -0.4504 | 0.1245 |
| Tb927.6.4940 | 103.4016 | 144.1183 | 292.5627 | 132.0233 | 170.2889 | 178.0649 | 0.1641 | 0.1176 |
| Tb927.6.5050 | 265.8897 | 266.6189 | 192.3329 | 306.1987 | 262.4452 | 271.1933 | -0.2089 | 0.3415 |
| Tb927.6.5060 | 194.4934 | 175.3439 | 124.6100 | 152.3040 | 182.3093 | 170.7353 | -0.0281 | 0.0218 |
| Tb927.6.5080 | 24.6194 | 43.2355 | 46.0515 | 41.3567 | 35.3934 | 39.6658 | -0.0338 | 0.0143 |
| Tb927.6.5095 | 120.6352 | 103.2848 | 186.9150 | 74.7602 | 129.2192 | 118.9974 | 0.3423 | 0.3339 |
| Tb927.6.510 | 71.3963 | 40.8335 | 59.5961 | 119.6958 | 169.9550 | 134.9499 | -1.3082 | 3.0175 |
| Tb927.6.5140 | 507.1601 | 569.2673 | 346.7409 | 458.9004 | 498.5124 | 480.7321 | -0.0121 | 0.0133 |
| Tb927.6.520 | 29.5433 | 16.8138 | 35.2159 | 112.1403 | 112.1903 | 95.2841 | -1.9806 | 4.6208 |
| Tb927.6.5240 | 81.2441 | 110.4907 | 97.5209 | 15.5088 | 17.3628 | 8.1918 | 2.8086 | 8.8339 |
| Tb927.6.530 | 7.3858 | 9.6079 | 2.7089 | 7.1579 | 4.0068 | 3.4492 | 0.4426 | 0.0911 |
| Tb927.6.560 | 34.4672 | 7.2059 | 16.2535 | 69.1929 | 58.4325 | 62.5167 | -1.7146 | 1.9968 |
| Tb927.6.570 | 613.0236 | 271.4228 | 465.9331 | 543.9997 | 493.1700 | 440.6351 | -0.1310 | 0.1420 |
| Tb927.6.590 | 81.2441 | 76.8631 | 78.5585 | 39.3684 | 31.0527 | 40.5281 | 1.0950 | 1.9040 |
| Tb927.6.600 | 61.5486 | 19.2158 | 5.4178 | 235.4151 | 201.0077 | 285.4212 | -3.0513 | 8.8212 |
| Tb927.6.610 | 142.7926 | 213.7755 | 238.3844 | 212.7484 | 214.3637 | 222.0422 | -0.1282 | 0.1444 |
| Tb927.6.630 | 356.9816 | 196.9617 | 306.1072 | 248.9356 | 186.3161 | 165.9927 | 0.5152 | 0.9214 |
| Tb927.6.660 | 29.5433 | 21.6177 | 13.5446 | 14.3158 | 30.7188 | 10.3476 | 0.2247 | 0.0707 |
| Tb927.6.670 | 66.4724 | 134.5104 | 83.9763 | 180.1403 | 177.9686 | 153.0582 | -0.8399 | 1.6320 |
| Tb927.6.680 | 236.3464 | 110.4907 | 83.9763 | 183.3215 | 200.0060 | 159.5254 | -0.3307 | 0.3079 |
| Tb927.6.690 | 142.7926 | 122.5006 | 143.5724 | 135.9999 | 120.5378 | 141.8483 | 0.0370 | 0.0285 |
| Tb927.6.710 | 477.6168 | 365.0997 | 715.1532 | 543.9997 | 735.9152 | 545.4046 | -0.2317 | 0.3422 |
| Tb927.6.730 | 14.7717 | 38.4316 | 75.8496 | 47.7193 | 35.7273 | 18.9706 | 0.3252 | 0.1328 |
| Tb927.6.815 | 71.3963 | 81.6670 | 83.9763 | 42.1520 | 94.8275 | 73.2955 | 0.1708 | 0.1035 |
| Tb927.6.850 | 96.0157 | 74.4611 | 89.3941 | 167.0175 | 143.2430 | 147.4532 | -0.8178 | 1.8463 |
| Tb927.6.860 | 4.9239 | 26.4217 | 8.1267 | 74.7602 | 57.0969 | 84.0742 | -2.4350 | 3.3535 |
| Tb927.6.880 | 37638.1708 | 37038.4064 | 37101.2789 | 34071.9603 | 34950.9614 | 35137.4196 | 0.1018 | 1.2126 |
| Tb927.6.900 | 273.2756 | 220.9814 | 251.9290 | 224.6783 | 229.0553 | 217.2995 | 0.1523 | 0.2380 |
| Tb927.6.910 | 236.3464 | 158.5301 | 227.5487 | 162.6432 | 201.0077 | 141.8483 | 0.2971 | 0.4127 |
| Tb927.6.960 | 145.2546 | 148.9223 | 148.9902 | 16.3041 | 18.0306 | 24.5755 | 2.9155 | 16.7867 |
| Tb927.6.970 | 108.3255 | 165.7361 | 167.9526 | 17.8947 | 17.0289 | 28.0247 | 2.8166 | 12.7365 |
| Tb927.6.980 | 140.3307 | 163.3341 | 105.6476 | 17.0994 | 19.7001 | 24.5755 | 2.7427 | 13.0090 |
| Tb927.6.990 | 7.3858 | 7.2059 | 8.1267 | 0.3977 | 0.3339 | 1.2934 | 3.5163 | 1.3366 |
| Tb927.7.1000 | 455.4593 | 461.1786 | 688.0640 | 513.7775 | 417.7086 | 430.2876 | 0.2343 | 0.4506 |
| Tb927.7.1020 | 135.4068 | 141.7163 | 176.0794 | 308.1870 | 225.3824 | 242.7374 | -0.7791 | 2.2486 |
| Tb927.7.1025 | 201.8793 | 76.8631 | 140.8635 | 146.3391 | 85.1444 | 122.4466 | 0.2455 | 0.1885 |
| Tb927.7.1030 | 49.2388 | 96.0789 | 73.1407 | 26.2456 | 83.1410 | 31.9051 | 0.6259 | 0.4198 |
| Tb927.7.1070 | 164.9501 | 201.7656 | 300.6894 | 226.6666 | 236.4011 | 269.0375 | -0.1375 | 0.1498 |
| Tb927.7.1100 | 169.8740 | 72.0592 | 100.2298 | 57.6608 | 50.0850 | 65.1036 | 0.9866 | 1.5109 |
| Tb927.7.1110 | 371.7533 | 355.4918 | 503.8579 | 435.8360 | 518.5464 | 452.7073 | -0.1963 | 0.3803 |
| Tb927.7.1140 | 19.6955 | 26.4217 | 8.1267 | 82.7134 | 77.1309 | 68.9840 | -2.0600 | 3.3961 |
| Tb927.7.1150 | 64.0105 | 146.5203 | 94.8120 | 63.2280 | 124.2107 | 128.4827 | -0.0477 | 0.0229 |
| Tb927.7.1170 | 142.7926 | 194.5597 | 195.0418 | 157.8713 | 134.2277 | 144.4352 | 0.2858 | 0.4202 |
| Tb927.7.1172 | 68.9344 | 55.2454 | 78.5585 | 69.5906 | 91.8224 | 72.4332 | -0.2106 | 0.1609 |
| Tb927.7.1180 | 41.8530 | 45.6375 | 32.5070 | 29.0292 | 6.3441 | 12.0722 | 1.3438 | 0.9481 |
| Tb927.7.1200 | 507.1601 | 482.7963 | 479.4777 | 349.1460 | 429.7290 | 360.8724 | 0.3659 | 1.2422 |
| Tb927.7.1210 | 24.6194 | 40.8335 | 46.0515 | 5.5672 | 3.3390 | 4.7426 | 3.0344 | 4.5069 |
| Tb927.7.1220 | 196.9554 | 254.6090 | 184.2061 | 263.2513 | 252.4282 | 219.4553 | -0.2072 | 0.3125 |
| Tb927.7.1230 | 9.8478 | 9.6079 | 24.3802 | 74.7602 | 55.0935 | 72.0020 | -2.2224 | 3.2480 |
| Tb927.7.1240 | 51.7008 | 184.9518 | 195.0418 | 77.9415 | 98.8343 | 93.9907 | 0.6709 | 0.6676 |
| Tb927.7.1260 | 384.0630 | 252.2070 | 406.3370 | 102.1988 | 118.5344 | 97.0087 | 1.7110 | 11.3456 |
| Tb927.7.1280 | 460.3832 | 331.4721 | 365.7033 | 94.2456 | 132.2243 | 83.6431 | 1.8975 | 13.2219 |
| Tb927.7.1290 | 34.4672 | 144.1183 | 105.6476 | 83.5087 | 115.8632 | 70.7086 | 0.0728 | 0.0310 |
| Tb927.7.1300 | 216.6509 | 317.0603 | 289.8537 | 344.3741 | 213.0281 | 224.1979 | 0.0756 | 0.0675 |

| | | | | | | | | |
|---|---|---|---|---|---|---|---|---|
| Tb927.7.1310 | 416.0682 | 542.8456 | 449.6796 | 255.6958 | 321.5455 | 333.2788 | 0.6303 | 2.5506 |
| Tb927.7.1320 | 61.5486 | 81.6670 | 100.2298 | 44.9357 | 45.4104 | 38.8035 | 0.9105 | 1.3546 |
| Tb927.7.1340 | 56.6247 | 84.0690 | 62.3050 | 48.5146 | 51.4206 | 36.6477 | 0.5720 | 0.5643 |
| Tb927.7.1370 | 413.6063 | 374.7076 | 474.0599 | 462.4793 | 447.7596 | 418.6465 | -0.0765 | 0.1258 |
| Tb927.7.1380 | 100.9396 | 156.1282 | 83.9763 | 98.2222 | 121.2056 | 134.5188 | -0.0488 | 0.0299 |
| Tb927.7.1400 | 130.4829 | 122.5006 | 102.9387 | 206.3859 | 249.4231 | 232.8209 | -0.9498 | 3.2861 |
| Tb927.7.1410 | 113.2493 | 98.4808 | 59.5961 | 77.5438 | 59.4342 | 121.5843 | 0.0753 | 0.0390 |
| Tb927.7.1430 | 376.6771 | 456.3747 | 400.9192 | 326.0817 | 296.5030 | 465.2107 | 0.1834 | 0.2741 |
| Tb927.7.1450 | 120.6352 | 43.2355 | 100.2298 | 84.7017 | 78.1326 | 80.1939 | 0.1170 | 0.0684 |
| Tb927.7.1470 | 78.7821 | 55.2454 | 18.9624 | 99.4152 | 120.8717 | 122.0154 | -1.1521 | 1.5757 |
| Tb927.7.1490 | 137.8688 | 124.9025 | 100.2298 | 134.4093 | 148.9193 | 144.4352 | -0.2340 | 0.2827 |
| Tb927.7.1500 | 211.7270 | 240.1972 | 184.2061 | 233.8244 | 275.4673 | 234.9767 | -0.2246 | 0.3659 |
| Tb927.7.1510 | 184.6457 | 139.3144 | 184.2061 | 144.3508 | 143.9108 | 178.9272 | 0.1202 | 0.1235 |
| Tb927.7.1520 | 517.0078 | 374.7076 | 558.0362 | 604.8418 | 655.7792 | 623.4427 | -0.3807 | 1.2436 |
| Tb927.7.1530 | 29.5433 | 69.6572 | 124.6100 | 29.8245 | 53.7579 | 36.2166 | 0.8945 | 0.7379 |
| Tb927.7.1540 | 81.2441 | 112.8927 | 81.2674 | 103.7894 | 110.5208 | 135.8122 | -0.3428 | 0.3843 |
| Tb927.7.1550 | 280.6614 | 196.9617 | 279.0181 | 301.0291 | 259.4401 | 301.8049 | -0.1902 | 0.2940 |
| Tb927.7.1560 | 91.0919 | 62.4513 | 56.8872 | 24.6550 | 73.1241 | 36.6477 | 0.6448 | 0.4751 |
| Tb927.7.1570 | 17.2336 | 19.2158 | 18.9624 | 36.5848 | 27.0459 | 17.2460 | -0.5468 | 0.2612 |
| Tb927.7.1600 | 406.2204 | 336.2761 | 303.3983 | 377.3799 | 445.0884 | 348.8002 | -0.1626 | 0.2752 |
| Tb927.7.1610 | 785.3595 | 557.2575 | 696.1908 | 554.3389 | 562.2873 | 587.6572 | 0.2579 | 0.7624 |
| Tb927.7.1620 | 211.7270 | 223.3834 | 127.3189 | 399.2513 | 458.1105 | 454.4319 | -1.2160 | 6.5603 |
| Tb927.7.1650 | 91.0919 | 129.7065 | 243.8022 | 216.7250 | 142.9091 | 148.7467 | -0.1348 | 0.0919 |
| Tb927.7.1660 | 384.0630 | 264.2169 | 279.0181 | 285.5203 | 262.7791 | 322.0689 | 0.0928 | 0.1133 |
| Tb927.7.1690 | 265.8897 | 206.5696 | 162.5348 | 531.6723 | 527.5617 | 461.7615 | -1.2567 | 8.4623 |
| Tb927.7.1700 | 169.8740 | 269.0209 | 159.8259 | 197.2397 | 166.2821 | 232.3898 | 0.0108 | 0.0081 |
| Tb927.7.1710 | 152.6404 | 108.0887 | 105.6476 | 89.0760 | 49.4172 | 52.6003 | 0.9409 | 1.4954 |
| Tb927.7.1760 | 285.5853 | 247.4031 | 257.3468 | 392.4910 | 394.0018 | 351.3871 | -0.5261 | 1.9829 |
| Tb927.7.1780 | 115.7113 | 110.4907 | 54.1783 | 156.6783 | 96.4970 | 85.7988 | -0.2686 | 0.2008 |
| Tb927.7.1790 | 81.2441 | 110.4907 | 83.9763 | 264.0467 | 247.4198 | 252.6538 | -1.4674 | 7.4629 |
| Tb927.7.1800 | 81.2441 | 81.6670 | 102.9387 | 58.4561 | 43.7409 | 50.4445 | 0.7990 | 1.2126 |
| Tb927.7.1830 | 691.8057 | 710.9837 | 850.5988 | 609.6137 | 588.9992 | 579.0343 | 0.3403 | 1.5526 |
| Tb927.7.1840 | 263.4278 | 249.8051 | 241.0933 | 220.7016 | 209.0213 | 220.3176 | 0.2156 | 0.4029 |
| Tb927.7.1870 | 642.5669 | 684.5620 | 809.9651 | 577.8009 | 577.6467 | 571.7047 | 0.3054 | 1.2394 |
| Tb927.7.1880 | 265.8897 | 252.2070 | 257.3468 | 224.6783 | 225.3824 | 221.6110 | 0.2072 | 0.3927 |
| Tb927.7.190 | 128.0210 | 69.6572 | 116.4833 | 142.7602 | 125.5463 | 172.4599 | -0.4905 | 0.6510 |
| Tb927.7.1900 | 231.4226 | 281.0307 | 178.7883 | 170.1987 | 180.6398 | 209.1077 | 0.3078 | 0.4915 |
| Tb927.7.1950 | 17.2336 | 4.8039 | 8.1267 | 22.6667 | 18.6984 | 5.1738 | -0.6268 | 0.1872 |
| Tb927.7.1960 | 236.3464 | 115.2947 | 148.9902 | 97.8245 | 101.1716 | 114.6859 | 0.6752 | 1.1280 |
| Tb927.7.1970 | 4.9239 | 36.0296 | 13.5446 | 21.8713 | 18.3645 | 6.4672 | 0.2262 | 0.0575 |
| Tb927.7.2010 | 199.4173 | 122.5006 | 121.9011 | 96.6315 | 93.8258 | 122.8777 | 0.5048 | 0.7165 |
| Tb927.7.2020 | 206.8031 | 127.3045 | 157.1170 | 111.7426 | 113.5259 | 111.6678 | 0.5436 | 0.9902 |
| Tb927.7.2040 | 315.1286 | 372.3056 | 379.2479 | 460.8887 | 402.3493 | 387.6037 | -0.2306 | 0.5254 |
| Tb927.7.2050 | 78.7821 | 9.6079 | 24.3802 | 53.6842 | 42.7392 | 58.2052 | -0.4531 | 0.2077 |
| Tb927.7.2060 | 169.8740 | 60.0493 | 27.0891 | 147.9298 | 115.5293 | 109.9432 | -0.5344 | 0.3630 |
| Tb927.7.2070 | 300.3569 | 259.4130 | 140.8635 | 199.2280 | 168.6194 | 203.5027 | 0.2986 | 0.3729 |
| Tb927.7.2080 | 110.7874 | 69.6572 | 40.6337 | 56.4678 | 82.8071 | 76.3135 | 0.0409 | 0.0191 |
| Tb927.7.2105 | 320.0525 | 477.9924 | 316.9429 | 408.3975 | 407.3578 | 450.9827 | -0.1814 | 0.3084 |
| Tb927.7.2110 | 123.0971 | 302.6485 | 243.8022 | 151.5087 | 184.6466 | 181.0829 | 0.3722 | 0.4477 |
| Tb927.7.2120 | 428.3779 | 470.7865 | 433.4262 | 544.7951 | 671.8064 | 579.4654 | -0.4306 | 1.7785 |
| Tb927.7.2150 | 807.5170 | 999.2203 | 994.1712 | 636.2570 | 630.0689 | 654.0543 | 0.5441 | 4.1238 |
| Tb927.7.2170 | 44.3150 | 2.4020 | 5.4178 | 27.0409 | 19.0323 | 26.3001 | -0.4674 | 0.1347 |
| Tb927.7.2190 | 199.4173 | 122.5006 | 176.0794 | 170.9941 | 217.3688 | 195.3109 | -0.2313 | 0.2885 |
| Tb927.7.220 | 137.8688 | 148.9223 | 287.1448 | 144.7485 | 195.9992 | 173.3222 | 0.1535 | 0.1298 |
| Tb927.7.2220 | 519.4698 | 578.8752 | 815.3830 | 695.9061 | 683.8268 | 652.3297 | -0.0893 | 0.1399 |
| Tb927.7.2230 | 24.6194 | 91.2749 | 46.0515 | 23.0643 | 1.0017 | 12.9345 | 2.1359 | 1.3739 |
| Tb927.7.2250 | 105.8635 | 141.7163 | 67.7228 | 55.2748 | 58.4325 | 45.7019 | 0.9877 | 1.6054 |
| Tb927.7.2260 | 832.1364 | 665.3462 | 658.2660 | 601.2629 | 738.2525 | 634.6526 | 0.1271 | 0.2680 |
| Tb927.7.2270 | 684.4199 | 506.8161 | 679.9373 | 758.3388 | 777.6526 | 754.9434 | -0.2937 | 1.0193 |
| Tb927.7.2280 | 430.8399 | 444.3648 | 325.0696 | 407.2045 | 450.4308 | 437.1860 | -0.1067 | 0.1785 |
| Tb927.7.2290 | 243.7323 | 96.0789 | 165.2437 | 88.6783 | 85.8122 | 51.7380 | 1.1567 | 2.0475 |
| Tb927.7.2300 | 36.9291 | 12.0099 | 37.9248 | 42.1520 | 32.7222 | 49.1511 | -0.5198 | 0.2977 |
| Tb927.7.2310 | 492.3884 | 410.7372 | 539.0738 | 540.4208 | 532.2363 | 470.8156 | -0.1003 | 0.1819 |
| Tb927.7.2320 | 167.4121 | 184.9518 | 132.7368 | 426.6899 | 502.5192 | 407.8678 | -1.4590 | 10.7891 |
| Tb927.7.2350 | 78.7821 | 62.4513 | 73.1407 | 7.9532 | 6.6780 | 9.0541 | 3.1832 | 9.9268 |
| Tb927.7.2380 | 132.9449 | 93.6769 | 59.5961 | 106.5730 | 83.4749 | 101.7514 | -0.0224 | 0.0131 |
| Tb927.7.2390 | 17.2336 | 12.0099 | 18.9624 | 20.2807 | 13.6899 | 34.0608 | -0.4980 | 0.2010 |
| Tb927.7.2420 | 142.7926 | 194.5597 | 181.4972 | 115.3216 | 204.0128 | 157.8008 | 0.1196 | 0.1021 |
| Tb927.7.2450 | 7.3858 | 2.4020 | 13.5446 | 0.7953 | 0.3339 | 0.4311 | 3.9019 | 1.4615 |
| Tb927.7.2490 | 68.9344 | 72.0592 | 35.2159 | 14.3158 | 8.3475 | 22.8509 | 1.9639 | 2.5966 |

| | | | | | | | | |
|---|---|---|---|---|---|---|---|---|
| Tb927.7.2500 | 54.1627 | 69.6572 | 73.1407 | 70.7836 | 83.4749 | 40.5281 | 0.0125 | 0.0059 |
| Tb927.7.2510 | 1349.1443 | 1376.3299 | 1392.3815 | 1369.1455 | 1425.4182 | 1248.6100 | 0.0259 | 0.0599 |
| Tb927.7.2520 | 174.7979 | 146.5203 | 81.2674 | 264.0467 | 225.3824 | 209.9700 | -0.7912 | 1.7032 |
| Tb927.7.2550 | 27.0814 | 79.2651 | 46.0515 | 16.3041 | 35.7273 | 34.4920 | 0.8182 | 0.5702 |
| Tb927.7.2570 | 231.4226 | 245.0011 | 219.4220 | 190.8771 | 195.6653 | 222.0422 | 0.1949 | 0.3172 |
| Tb927.7.2580 | 430.8399 | 341.0800 | 295.2716 | 439.4150 | 489.8310 | 433.7368 | -0.3512 | 0.9426 |
| Tb927.7.260 | 22.1575 | 33.6276 | 10.8357 | 45.3333 | 35.7273 | 83.2119 | -1.2892 | 1.0752 |
| Tb927.7.2600 | 54.1627 | 28.8237 | 75.8496 | 42.9473 | 40.4019 | 27.5936 | 0.5098 | 0.3491 |
| Tb927.7.2620 | 132.9449 | 266.6189 | 246.5111 | 195.6490 | 180.9737 | 172.8911 | 0.2326 | 0.2689 |
| Tb927.7.2630 | 1095.5642 | 1580.4975 | 1186.5041 | 888.3738 | 992.3502 | 718.2957 | 0.5718 | 2.6429 |
| Tb927.7.2640 | 113.2493 | 153.7262 | 86.6852 | 71.1813 | 163.9448 | 134.0876 | -0.0597 | 0.0308 |
| Tb927.7.2650 | 2.4619 | 9.6079 | 40.6337 | 41.3567 | 28.7154 | 18.5394 | -0.7678 | 0.2938 |
| Tb927.7.2680 | 73.8583 | 50.4414 | 89.3941 | 127.6491 | 161.2736 | 113.8236 | -0.9211 | 1.6425 |
| Tb927.7.2690 | 24.6194 | 64.8532 | 70.4318 | 83.9064 | 55.7613 | 66.3971 | -0.3689 | 0.2464 |
| Tb927.7.2700 | 211.7270 | 105.6868 | 138.1546 | 145.9415 | 82.8071 | 114.2547 | 0.4106 | 0.4334 |
| Tb927.7.2710 | 2220.6718 | 2178.5885 | 2505.7450 | 1703.5781 | 1795.3792 | 1936.7251 | 0.3445 | 2.9145 |
| Tb927.7.2730 | 608.0997 | 619.7087 | 484.8955 | 262.8537 | 243.7469 | 291.4573 | 1.1044 | 9.6626 |
| Tb927.7.2740 | 49.2388 | 33.6276 | 59.5961 | 42.9473 | 20.7018 | 64.6725 | 0.1503 | 0.0620 |
| Tb927.7.2750 | 177.2598 | 144.1183 | 116.4833 | 219.1110 | 201.0077 | 308.7033 | -0.7314 | 1.6023 |
| Tb927.7.2760 | 22.1575 | 28.8237 | 18.9624 | 17.8947 | 29.7171 | 15.9525 | 0.1385 | 0.0469 |
| Tb927.7.2770 | 534.2414 | 324.2662 | 392.7925 | 473.6138 | 485.1564 | 413.4727 | -0.1334 | 0.1974 |
| Tb927.7.2780 | 425.9160 | 410.7372 | 501.1490 | 645.4032 | 692.5082 | 573.4293 | -0.5173 | 2.5005 |
| Tb927.7.2790 | 864.1417 | 499.6102 | 614.9234 | 498.6664 | 541.5855 | 531.1766 | 0.3324 | 0.7920 |
| Tb927.7.280 | 34.4672 | 36.0296 | 62.3050 | 102.9941 | 54.4257 | 62.9479 | -0.7370 | 0.6670 |
| Tb927.7.2800 | 96.0157 | 103.2848 | 130.0278 | 79.1345 | 83.8088 | 64.6725 | 0.5288 | 0.7383 |
| Tb927.7.2860 | 2.4619 | 7.2059 | 2.7089 | 3.1813 | 1.6695 | 6.0361 | 0.2006 | 0.0274 |
| Tb927.7.2870 | 4.9239 | 16.8138 | 5.4178 | 4.3743 | 3.3390 | 2.5869 | 1.4057 | 0.4555 |
| Tb927.7.2940 | 9.8478 | 7.2059 | 10.8357 | 6.7602 | 4.0068 | 1.2934 | 1.2031 | 0.3645 |
| Tb927.7.2950 | 164.9501 | 172.9420 | 51.4694 | 46.9240 | 77.1309 | 55.1872 | 1.1223 | 1.4646 |
| Tb927.7.2960 | 71.3963 | 19.2158 | 35.2159 | 33.8012 | 45.4104 | 24.1444 | 0.2820 | 0.1245 |
| Tb927.7.2970 | 278.1995 | 365.0997 | 400.9192 | 176.9590 | 189.3212 | 184.5321 | 0.9210 | 4.6109 |
| Tb927.7.2980 | 17.2336 | 43.2355 | 35.2159 | 28.2339 | 23.7069 | 28.8870 | 0.2442 | 0.1091 |
| Tb927.7.2985 | 17.2336 | 24.0197 | 32.5070 | 24.6550 | 23.3730 | 34.0608 | -0.1584 | 0.0610 |
| Tb927.7.2990 | 420.9921 | 360.2958 | 276.3092 | 390.5027 | 343.5829 | 378.9807 | -0.0707 | 0.0911 |
| Tb927.7.300 | 521.9317 | 562.0614 | 495.7312 | 476.3974 | 504.5226 | 473.8337 | 0.1197 | 0.2774 |
| Tb927.7.3020 | 29.5433 | 31.2256 | 18.9624 | 32.6082 | 17.3628 | 30.6116 | -0.0077 | 0.0027 |
| Tb927.7.3025 | 29.5433 | 36.0296 | 46.0515 | 25.4503 | 32.0544 | 32.7674 | 0.3022 | 0.1684 |
| Tb927.7.3030 | 497.3123 | 343.4820 | 243.8022 | 395.2747 | 352.9321 | 374.6692 | -0.0473 | 0.0430 |
| Tb927.7.3040 | 103.4016 | 189.7558 | 121.9011 | 190.8771 | 225.7163 | 146.1598 | -0.4376 | 0.5690 |
| Tb927.7.3050 | 300.3569 | 312.2563 | 208.5863 | 193.6607 | 232.0604 | 179.3583 | 0.4426 | 0.9214 |
| Tb927.7.3060 | 376.6771 | 336.2761 | 428.0083 | 445.3799 | 426.3900 | 498.8404 | -0.2663 | 0.6839 |
| Tb927.7.3080 | 115.7113 | 170.5400 | 200.4596 | 100.2105 | 117.8666 | 127.1892 | 0.4929 | 0.7649 |
| Tb927.7.3090 | 285.5853 | 302.6485 | 311.5250 | 215.5321 | 248.4214 | 182.3764 | 0.4755 | 1.2601 |
| Tb927.7.3100 | 100.9396 | 76.8631 | 173.3705 | 89.4736 | 118.2005 | 62.5167 | 0.3714 | 0.3114 |
| Tb927.7.3130 | 34.4672 | 33.6276 | 29.7980 | 4.7719 | 7.6797 | 7.7607 | 2.2760 | 2.7255 |
| Tb927.7.3140 | 2.4619 | 16.8138 | 5.4178 | 27.8362 | 28.0476 | 32.7674 | -1.8293 | 1.1922 |
| Tb927.7.3150 | 123.0971 | 81.6670 | 46.0515 | 69.5906 | 82.1394 | 69.8463 | 0.1834 | 0.1176 |
| Tb927.7.3180 | 1415.6167 | 1198.5840 | 1454.6865 | 1216.0462 | 1250.4547 | 1426.6749 | 0.0630 | 0.1454 |
| Tb927.7.320 | 4.9239 | 4.8039 | 2.7089 | 16.3041 | 8.3475 | 9.9164 | -1.4645 | 0.4890 |
| Tb927.7.3220 | 32.0052 | 69.6572 | 5.4178 | 31.4152 | 19.0323 | 26.3001 | 0.4907 | 0.1948 |
| Tb927.7.3270 | 105.8635 | 117.6966 | 70.4318 | 143.9531 | 145.2464 | 172.4599 | -0.6449 | 1.1395 |
| Tb927.7.3280 | 164.9501 | 88.8730 | 119.1922 | 213.5438 | 232.7282 | 164.2681 | -0.7120 | 1.3544 |
| Tb927.7.3290 | 487.4645 | 369.9037 | 438.8440 | 416.3507 | 489.4971 | 431.5810 | -0.0463 | 0.0636 |
| Tb927.7.3300 | 694.2677 | 696.5718 | 644.7214 | 870.8768 | 855.7852 | 710.9661 | -0.2598 | 0.9178 |
| Tb927.7.3310 | 142.7926 | 84.0690 | 105.6476 | 141.5672 | 247.0859 | 177.6337 | -0.7693 | 1.3161 |
| Tb927.7.3380 | 2.4619 | 19.2158 | 16.2535 | 172.5847 | 162.2753 | 162.9746 | -3.7192 | 12.4241 |
| Tb927.7.340 | 376.6771 | 516.4240 | 417.1727 | 468.4442 | 439.4121 | 506.6011 | -0.1088 | 0.1873 |
| Tb927.7.3400 | 221.5748 | 247.4031 | 287.1448 | 226.2689 | 256.7689 | 208.6765 | 0.1255 | 0.1685 |
| Tb927.7.3420 | 128.0210 | 175.3439 | 138.1546 | 275.5788 | 260.4418 | 251.7915 | -0.8334 | 2.9835 |
| Tb927.7.3440 | 2.4619 | 21.6177 | 2.7089 | 25.0526 | 19.0323 | 19.4017 | -1.2257 | 0.4986 |
| Tb927.7.3470 | 66.4724 | 62.4513 | 100.2298 | 83.5087 | 147.2498 | 94.8530 | -0.5133 | 0.5240 |
| Tb927.7.350 | 96.0157 | 192.1578 | 167.9526 | 154.2923 | 154.2617 | 143.5729 | 0.0120 | 0.0085 |
| Tb927.7.3500 | 283.1233 | 422.7471 | 349.4498 | 38.9707 | 44.4087 | 40.5281 | 3.0892 | 37.3811 |
| Tb927.7.3510 | 290.5092 | 309.8544 | 495.7312 | 262.4560 | 326.2201 | 303.9606 | 0.2926 | 0.4818 |
| Tb927.7.3520 | 51.7008 | 84.0690 | 94.8120 | 145.9415 | 143.2430 | 118.9974 | -0.8281 | 1.4724 |
| Tb927.7.3540 | 147.7165 | 196.9617 | 127.3189 | 213.1461 | 245.4164 | 245.3243 | -0.5726 | 1.3111 |
| Tb927.7.3550 | 903.5328 | 1083.2893 | 1411.3439 | 898.3154 | 781.3255 | 784.6927 | 0.4621 | 1.9007 |
| Tb927.7.3570 | 12.3097 | 26.4217 | 29.7980 | 44.9357 | 11.0187 | 12.0722 | 0.0087 | 0.0024 |
| Tb927.7.3610 | 219.1128 | 160.9321 | 173.3705 | 192.4677 | 208.3535 | 179.3583 | -0.0683 | 0.0686 |
| Tb927.7.3645 | 22.1575 | 48.0394 | 40.6337 | 5.9649 | 25.0425 | 0.8623 | 1.7890 | 0.8842 |

| | | | | | | | | |
|---|---|---|---|---|---|---|---|---|
| Tb927.7.3670 | 992.1627 | 761.4251 | 804.5473 | 599.6722 | 723.2270 | 716.5711 | 0.3270 | 1.1857 |
| Tb927.7.3690 | 253.5800 | 245.0011 | 325.0696 | 198.0350 | 183.6449 | 125.0335 | 0.6978 | 1.7264 |
| Tb927.7.3700 | 32.0052 | 38.4316 | 5.4178 | 1005.2861 | 1043.7708 | 1082.1861 | -5.3310 | 70.6295 |
| Tb927.7.3740 | 440.6876 | 355.4918 | 357.5766 | 333.2396 | 396.3391 | 353.9740 | 0.0907 | 0.1381 |
| Tb927.7.3750 | 14.7717 | 16.8138 | 18.9624 | 3.5789 | 6.6780 | 5.1738 | 1.7060 | 0.9994 |
| Tb927.7.3760 | 14.7717 | 12.0099 | 18.9624 | 1.9883 | 6.6780 | 1.2934 | 2.1784 | 1.0750 |
| Tb927.7.3770 | 96.0157 | 127.3045 | 86.6852 | 126.4561 | 129.5531 | 145.7287 | -0.3698 | 0.4845 |
| Tb927.7.3800 | 12.3097 | 45.6375 | 46.0515 | 60.4444 | 53.4240 | 55.6183 | -0.7084 | 0.5274 |
| Tb927.7.3820 | 66.4724 | 52.8434 | 21.6713 | 35.7895 | 23.0391 | 57.3429 | 0.2879 | 0.1319 |
| Tb927.7.3850 | 29.5433 | 79.2651 | 18.9624 | 32.6082 | 40.0680 | 22.8509 | 0.4256 | 0.2052 |
| Tb927.7.3860 | 445.6115 | 312.2563 | 311.5250 | 353.1226 | 322.2133 | 293.1819 | 0.1438 | 0.2154 |
| Tb927.7.3870 | 19.6955 | 14.4118 | 10.8357 | 10.3392 | 18.3645 | 12.0722 | 0.1420 | 0.0384 |
| Tb927.7.3900 | 51.7008 | 45.6375 | 18.9624 | 69.1929 | 48.7494 | 55.1872 | -0.5645 | 0.4202 |
| Tb927.7.3920 | 32.0052 | 19.2158 | 29.7980 | 691.5318 | 710.2049 | 633.7903 | -4.6582 | 52.2501 |
| Tb927.7.3930 | 46.7769 | 60.0493 | 113.7744 | 83.5087 | 94.1597 | 77.1758 | -0.2168 | 0.1474 |
| Tb927.7.3940 | 2.4619 | 14.4118 | 8.1267 | 152.7017 | 151.2566 | 109.9432 | -4.0420 | 10.2809 |
| Tb927.7.3970 | 162.4882 | 293.0406 | 241.0933 | 586.1518 | 569.2992 | 588.5195 | -1.3234 | 9.4102 |
| Tb927.7.4010 | 46.7769 | 16.8138 | 43.3426 | 69.9883 | 34.7256 | 17.6771 | -0.1988 | 0.0707 |
| Tb927.7.4020 | 44.3150 | 48.0394 | 40.6337 | 38.9707 | 29.7171 | 15.0902 | 0.6660 | 0.4524 |
| Tb927.7.4040 | 211.7270 | 206.5696 | 176.0794 | 185.7075 | 209.0213 | 223.7668 | -0.0553 | 0.0572 |
| Tb927.7.4050 | 613.0236 | 648.5324 | 736.8245 | 582.9705 | 541.2516 | 624.7361 | 0.1915 | 0.5476 |
| Tb927.7.4060 | 46.7769 | 153.7262 | 157.1170 | 209.5672 | 292.4962 | 193.1551 | -0.9619 | 1.4665 |
| Tb927.7.4070 | 68.9344 | 170.5400 | 135.4457 | 219.5087 | 278.1385 | 210.8323 | -0.9186 | 1.9084 |
| Tb927.7.4090 | 24.6194 | 14.4118 | 29.7980 | 34.5965 | 5.6763 | 24.1444 | 0.0943 | 0.0230 |
| Tb927.7.4100 | 718.8871 | 653.3364 | 628.4679 | 555.5319 | 537.5787 | 495.3912 | 0.3333 | 1.4541 |
| Tb927.7.4150 | 381.6010 | 317.0603 | 287.1448 | 420.3273 | 414.7035 | 443.6532 | -0.3732 | 1.1492 |
| Tb927.7.4160 | 22.1575 | 36.0296 | 21.6713 | 25.8479 | 38.0646 | 26.3001 | -0.1732 | 0.0707 |
| Tb927.7.4190 | 12.3097 | 4.8039 | 2.7089 | 28.2339 | 37.7307 | 21.9886 | -2.1376 | 1.4466 |
| Tb927.7.4210 | 465.3071 | 458.7766 | 528.2381 | 548.3740 | 497.1768 | 421.6646 | -0.0163 | 0.0201 |
| Tb927.7.4220 | 246.1942 | 177.7459 | 192.3329 | 224.6783 | 262.7791 | 203.9339 | -0.1664 | 0.2154 |
| Tb927.7.4230 | 347.1338 | 362.6978 | 181.4972 | 208.7718 | 243.4130 | 202.6404 | 0.4479 | 0.7578 |
| Tb927.7.4260 | 270.8136 | 160.9321 | 154.4081 | 117.7075 | 154.5956 | 145.7287 | 0.4889 | 0.7549 |
| Tb927.7.4270 | 137.8688 | 254.6090 | 224.8398 | 240.9823 | 172.2923 | 208.2454 | -0.0096 | 0.0072 |
| Tb927.7.4280 | 14.7717 | 14.4118 | 21.6713 | 24.6550 | 18.3645 | 24.1444 | -0.4060 | 0.1719 |
| Tb927.7.4290 | 507.1601 | 530.8358 | 620.3412 | 707.4383 | 622.0553 | 632.9280 | -0.2446 | 0.7682 |
| Tb927.7.4320 | 86.1680 | 72.0592 | 46.0515 | 87.8830 | 93.8258 | 79.7627 | -0.3511 | 0.3257 |
| Tb927.7.4330 | 228.9606 | 225.7854 | 203.1685 | 217.1227 | 228.0536 | 185.8256 | 0.0607 | 0.0657 |
| Tb927.7.4340 | 4.9239 | 4.8039 | 13.5446 | 7.5556 | 4.0068 | 3.0180 | 0.6617 | 0.1572 |
| Tb927.7.4370 | 105.8635 | 273.8248 | 162.5348 | 225.4736 | 146.5820 | 126.3269 | 0.1232 | 0.0819 |
| Tb927.7.4410 | 204.3412 | 184.9518 | 219.4220 | 131.2280 | 118.2005 | 87.5234 | 0.8509 | 2.3443 |
| Tb927.7.4420 | 376.6771 | 302.6485 | 322.3607 | 327.2747 | 391.9984 | 383.2922 | -0.1385 | 0.2366 |
| Tb927.7.4430 | 167.4121 | 76.8631 | 111.0655 | 122.4795 | 112.1903 | 115.1170 | 0.0225 | 0.0143 |
| Tb927.7.4450 | 162.4882 | 112.8927 | 167.9526 | 97.0292 | 140.5718 | 71.5709 | 0.5159 | 0.6232 |
| Tb927.7.4460 | 514.5459 | 689.3659 | 847.8899 | 524.1167 | 669.8030 | 601.8852 | 0.1903 | 0.3487 |
| Tb927.7.4480 | 93.5538 | 57.6473 | 65.0139 | 51.2982 | 65.7783 | 64.6725 | 0.2509 | 0.1922 |
| Tb927.7.450 | 512.0840 | 372.3056 | 414.4638 | 358.6899 | 363.9508 | 295.3376 | 0.3510 | 0.9023 |
| Tb927.7.4515 | 448.0735 | 319.4623 | 371.1211 | 477.1928 | 441.7494 | 491.0797 | -0.3083 | 0.8294 |
| Tb927.7.4540 | 489.9265 | 369.9037 | 411.7548 | 376.5846 | 387.9916 | 450.5516 | 0.0659 | 0.0937 |
| Tb927.7.4570 | 27.0814 | 33.6276 | 24.3802 | 9.5439 | 11.0187 | 15.9525 | 1.2257 | 0.9220 |
| Tb927.7.4580 | 115.7113 | 158.5301 | 62.3050 | 159.0643 | 135.8972 | 118.1351 | -0.2896 | 0.2609 |
| Tb927.7.460 | 1747.9789 | 1640.5468 | 1584.7144 | 1053.8007 | 1192.3562 | 1251.6280 | 0.5082 | 5.1150 |
| Tb927.7.4610 | 19.6955 | 31.2256 | 5.4178 | 15.1111 | 23.7069 | 19.4017 | -0.0359 | 0.0099 |
| Tb927.7.4630 | 36.9291 | 28.8237 | 27.0891 | 28.2339 | 26.0442 | 23.7132 | 0.2529 | 0.1225 |
| Tb927.7.4640 | 56.6247 | 16.8138 | 56.8872 | 70.7836 | 57.4308 | 40.5281 | -0.3793 | 0.2144 |
| Tb927.7.4645 | 78.7821 | 129.7065 | 86.6852 | 136.7953 | 126.5480 | 125.0335 | -0.3926 | 0.4913 |
| Tb927.7.4660 | 315.1286 | 276.2268 | 251.9290 | 288.7016 | 287.8216 | 276.3671 | -0.0149 | 0.0156 |
| Tb927.7.4680 | 9.8478 | 24.0197 | 16.2535 | 57.6608 | 40.7358 | 40.5281 | -1.4675 | 1.3909 |
| Tb927.7.4700 | 433.3018 | 446.7668 | 398.2103 | 389.3098 | 401.3476 | 486.7682 | 0.0026 | 0.0031 |
| Tb927.7.4720 | 46.7769 | 76.8631 | 59.5961 | 50.1052 | 63.7749 | 51.3068 | 0.1498 | 0.0919 |
| Tb927.7.4730 | 22.1575 | 62.4513 | 27.0891 | 513.7775 | 512.5362 | 397.9513 | -3.6596 | 28.8320 |
| Tb927.7.4750 | 38142.8689 | 48270.0270 | 39688.2913 | 5103.9742 | 5972.4657 | 5908.4776 | 2.8923 | 211.9746 |
| Tb927.7.4760 | 393.9107 | 444.3648 | 482.1866 | 502.2454 | 632.4062 | 579.8966 | -0.3784 | 1.2850 |
| Tb927.7.4770 | 157.5643 | 276.2268 | 216.7131 | 274.3858 | 243.0791 | 254.3784 | -0.2457 | 0.3573 |
| Tb927.7.4780 | 51.7008 | 38.4316 | 32.5070 | 34.1988 | 32.0544 | 21.9886 | 0.4761 | 0.3104 |
| Tb927.7.4800 | 4.9239 | 48.0394 | 27.0891 | 67.2046 | 51.4206 | 35.7854 | -0.9457 | 0.5736 |
| Tb927.7.4810 | 29.5433 | 64.8532 | 59.5961 | 70.7836 | 66.7800 | 50.4445 | -0.2901 | 0.1920 |
| Tb927.7.4830 | 347.1338 | 338.6780 | 216.7131 | 251.7192 | 233.0621 | 252.2227 | 0.2961 | 0.5304 |
| Tb927.7.4850 | 39.3911 | 31.2256 | 43.3426 | 48.5146 | 46.4121 | 44.4084 | -0.2937 | 0.1889 |
| Tb927.7.4860 | 39.3911 | 28.8237 | 18.9624 | 229.8478 | 183.9788 | 246.6177 | -2.9107 | 13.6392 |
| Tb927.7.4870 | 46.7769 | 96.0789 | 65.0139 | 97.8245 | 81.8055 | 114.2547 | -0.4961 | 0.5052 |

| | | | | | | | | |
|---|---|---|---|---|---|---|---|---|
| Tb927.7.4880 | 12.3097 | 21.6177 | 8.1267 | 9.1462 | 6.0102 | 20.2640 | 0.2602 | 0.0669 |
| Tb927.7.490 | 100.9396 | 127.3045 | 167.9526 | 148.7251 | 215.0315 | 148.7467 | -0.3762 | 0.4711 |
| Tb927.7.4900 | 9.8478 | 60.0493 | 21.6713 | 37.3801 | 35.7273 | 18.1083 | 0.0098 | 0.0030 |
| Tb927.7.4920 | 56.6247 | 136.9124 | 81.2674 | 56.0701 | 62.7732 | 58.6364 | 0.6330 | 0.6829 |
| Tb927.7.4925 | 2.4619 | 16.8138 | 2.7089 | 11.1345 | 19.7001 | 3.4492 | -0.6308 | 0.1432 |
| Tb927.7.4970 | 39.3911 | 9.6079 | 16.2535 | 22.2690 | 9.3492 | 26.7313 | 0.1659 | 0.0465 |
| Tb927.7.4990 | 49.2388 | 55.2454 | 40.6337 | 83.1111 | 42.4053 | 65.9659 | -0.3954 | 0.2827 |
| Tb927.7.5010 | 24.6194 | 14.4118 | 24.3802 | 11.1345 | 19.7001 | 15.5214 | 0.4464 | 0.1878 |
| Tb927.7.5040 | 278.1995 | 269.0209 | 316.9429 | 404.8185 | 403.6849 | 404.4186 | -0.4912 | 1.9556 |
| Tb927.7.5050 | 100.9396 | 72.0592 | 89.3941 | 127.6491 | 100.5038 | 111.6678 | -0.3736 | 0.4421 |
| Tb927.7.5080 | 56.6247 | 45.6375 | 46.0515 | 71.1813 | 59.7681 | 75.0201 | -0.4718 | 0.4447 |
| Tb927.7.5090 | 179.7218 | 223.3834 | 222.1309 | 206.7835 | 205.0145 | 177.2026 | 0.0849 | 0.0957 |
| Tb927.7.510 | 100.9396 | 148.9223 | 105.6476 | 805.2628 | 735.5813 | 787.7108 | -2.7065 | 44.4378 |
| Tb927.7.5100 | 194.4934 | 62.4513 | 132.7368 | 149.1227 | 141.2396 | 201.3470 | -0.3363 | 0.2933 |
| Tb927.7.5110 | 283.1233 | 374.7076 | 373.8301 | 414.7600 | 397.3408 | 335.4346 | -0.1548 | 0.2583 |
| Tb927.7.5130 | 98.4777 | 136.9124 | 140.8635 | 149.9181 | 136.2311 | 151.7647 | -0.2201 | 0.2566 |
| Tb927.7.5160 | 233.8845 | 273.8248 | 238.3844 | 209.9648 | 183.3110 | 222.0422 | 0.2799 | 0.5271 |
| Tb927.7.5200 | 413.6063 | 417.9431 | 444.2618 | 395.6723 | 478.4784 | 570.8424 | -0.1799 | 0.3347 |
| Tb927.7.5230 | 709.0393 | 653.3364 | 755.7869 | 480.7717 | 443.4189 | 453.5696 | 0.6195 | 4.8959 |
| Tb927.7.5250 | 492.3884 | 389.1194 | 365.7033 | 398.4559 | 348.9253 | 322.9312 | 0.2218 | 0.4504 |
| Tb927.7.530 | 32.0052 | 57.6473 | 73.1407 | 15.1111 | 21.7035 | 14.2279 | 1.6659 | 2.2105 |
| Tb927.7.5300 | 224.0367 | 281.0307 | 311.5250 | 170.5964 | 203.6789 | 156.5074 | 0.6187 | 1.7114 |
| Tb927.7.5320 | 132.9449 | 96.0789 | 65.0139 | 149.1227 | 140.5718 | 142.7106 | -0.5511 | 0.8056 |
| Tb927.7.5350 | 881.3753 | 698.9738 | 777.4582 | 1010.8533 | 1196.0291 | 1095.1206 | -0.4863 | 3.0729 |
| Tb927.7.5360 | 155.1024 | 170.5400 | 130.0278 | 219.1110 | 206.3501 | 228.5094 | -0.5177 | 1.2149 |
| Tb927.7.5390 | 1563.3332 | 1693.3902 | 1720.1601 | 1129.3562 | 1302.8770 | 1193.8539 | 0.4562 | 4.5069 |
| Tb927.7.540 | 1967.0917 | 2060.8919 | 2432.6043 | 1665.4027 | 1757.3146 | 1802.6375 | 0.3051 | 2.0603 |
| Tb927.7.5400 | 14.7717 | 12.0099 | 13.5446 | 22.2690 | 21.0357 | 15.0902 | -0.5360 | 0.2217 |
| Tb927.7.5410 | 27.0814 | 7.2059 | 16.2535 | 20.6784 | 28.3815 | 27.5936 | -0.6032 | 0.2756 |
| Tb927.7.5420 | 22.1575 | 9.6079 | 5.4178 | 12.3275 | 23.3730 | 13.7968 | -0.4068 | 0.1245 |
| Tb927.7.5430 | 22.1575 | 36.0296 | 27.0891 | 25.8479 | 38.3985 | 21.1263 | -0.0026 | 0.0009 |
| Tb927.7.5460 | 283.1233 | 285.8347 | 571.5807 | 415.1577 | 340.2439 | 466.0730 | -0.1020 | 0.0944 |
| Tb927.7.5490 | 32.0052 | 19.2158 | 43.3426 | 85.4970 | 62.4393 | 58.2052 | -1.1335 | 1.3037 |
| Tb927.7.5500 | 246.1942 | 172.9420 | 178.7883 | 187.6958 | 220.0400 | 194.4486 | -0.0098 | 0.0085 |
| Tb927.7.5580 | 29.5433 | 52.8434 | 59.5961 | 203.9999 | 190.6568 | 185.8256 | -2.0373 | 8.3907 |
| Tb927.7.5610 | 113.2493 | 98.4808 | 70.4318 | 76.3508 | 101.5055 | 70.7086 | 0.1849 | 0.1426 |
| Tb927.7.5615 | 2.4619 | 38.4316 | 32.5070 | 93.4502 | 75.7953 | 68.9840 | -1.7016 | 1.8219 |
| Tb927.7.5620 | 182.1837 | 144.1183 | 119.1922 | 110.5497 | 102.1733 | 128.0515 | 0.3901 | 0.5512 |
| Tb927.7.5630 | 27.0814 | 24.0197 | 24.3802 | 34.1988 | 19.0323 | 21.9886 | 0.0064 | 0.0024 |
| Tb927.7.5640 | 219.1128 | 220.9814 | 254.6379 | 305.4034 | 243.7469 | 308.2721 | -0.3044 | 0.5971 |
| Tb927.7.5650 | 105.8635 | 36.0296 | 73.1407 | 143.5555 | 162.2753 | 195.7420 | -1.2238 | 2.4070 |
| Tb927.7.5690 | 19.6955 | 52.8434 | 16.2535 | 4.7719 | 35.7273 | 11.6410 | 0.7682 | 0.2891 |
| Tb927.7.570 | 83.7060 | 182.5499 | 178.7883 | 164.6315 | 223.0451 | 148.3155 | -0.2707 | 0.2577 |
| Tb927.7.5700 | 376.6771 | 420.3451 | 265.4735 | 503.8360 | 565.6263 | 572.1359 | -0.6239 | 2.5099 |
| Tb927.7.5730 | 78.7821 | 91.2749 | 216.7131 | 214.3391 | 142.9091 | 153.0582 | -0.4062 | 0.3701 |
| Tb927.7.5740 | 142.7926 | 160.9321 | 121.9011 | 144.7485 | 117.1988 | 119.4285 | 0.1613 | 0.1695 |
| Tb927.7.5760 | 76.3202 | 91.2749 | 46.0515 | 99.4152 | 117.8666 | 112.0990 | -0.6176 | 0.8084 |
| Tb927.7.5770 | 142.7926 | 122.5006 | 92.1031 | 169.8011 | 164.9465 | 158.6631 | -0.4613 | 0.7764 |
| Tb927.7.5780 | 81.2441 | 60.0493 | 65.0139 | 84.3041 | 60.1020 | 106.9252 | -0.2826 | 0.2194 |
| Tb927.7.5790 | 19.6955 | 4.8039 | 5.4178 | 2.3860 | 15.3594 | 14.6591 | -0.1120 | 0.0206 |
| Tb927.7.5795 | 113.2493 | 156.1282 | 159.8259 | 69.1929 | 68.4495 | 69.4151 | 1.0505 | 2.9249 |
| Tb927.7.580 | 1181.7322 | 1114.5150 | 1056.4763 | 1046.2451 | 1033.0860 | 1052.0056 | 0.0994 | 0.3370 |
| Tb927.7.5820 | 152.6404 | 153.7262 | 205.8774 | 90.2690 | 114.8615 | 109.0809 | 0.7016 | 1.5670 |
| Tb927.7.5830 | 113.2493 | 146.5203 | 162.5348 | 134.0116 | 136.5650 | 95.2841 | 0.2039 | 0.2051 |
| Tb927.7.5870 | 150.1785 | 216.1775 | 246.5111 | 132.8186 | 178.3025 | 110.3744 | 0.5366 | 0.8659 |
| Tb927.7.5880 | 2.4619 | 9.6079 | 13.5446 | 1.9883 | 0.3339 | 0.8623 | 3.0149 | 1.0889 |
| Tb927.7.5900 | 96.0157 | 170.5400 | 146.2813 | 218.7133 | 175.9652 | 181.9452 | -0.4819 | 0.7856 |
| Tb927.7.5910 | 260.9659 | 120.0986 | 167.9526 | 230.2455 | 219.7061 | 283.2655 | -0.4170 | 0.5840 |
| Tb927.7.5920 | 388.9869 | 528.4338 | 409.0459 | 444.1869 | 362.2813 | 393.6398 | 0.1462 | 0.2544 |
| Tb927.7.5930 | 7.3858 | 21.6177 | 24.3802 | 20.6784 | 7.3458 | 6.8984 | 0.6094 | 0.2076 |
| Tb927.7.5940 | 7.3858 | 4.8039 | 2.7089 | 7.5556 | 4.6746 | 3.0180 | -0.0263 | 0.0044 |
| Tb927.7.5945 | 192.0315 | 199.3637 | 230.2576 | 297.0525 | 270.4588 | 280.6786 | -0.4502 | 1.2271 |
| Tb927.7.5950 | 22.1575 | 64.8532 | 35.2159 | 68.0000 | 41.4036 | 91.8349 | -0.7139 | 0.5230 |
| Tb927.7.5960 | 96.0157 | 69.6572 | 62.3050 | 30.6199 | 73.1241 | 83.6431 | 0.2844 | 0.1708 |
| Tb927.7.5970 | 12.3097 | 14.4118 | 29.7980 | 18.6900 | 13.6899 | 20.2640 | 0.0941 | 0.0263 |
| Tb927.7.5980 | 14.7717 | 7.2059 | 13.5446 | 9.5439 | 28.0476 | 17.2460 | -0.6333 | 0.2286 |
| Tb927.7.6010 | 68.9344 | 57.6473 | 70.4318 | 57.6608 | 59.1003 | 41.3904 | 0.3138 | 0.2479 |
| Tb927.7.6020 | 142.7926 | 144.1183 | 214.0042 | 156.6783 | 146.9159 | 164.6992 | 0.0932 | 0.0888 |
| Tb927.7.6030 | 59.0866 | 48.0394 | 46.0515 | 69.5906 | 52.0884 | 48.2888 | -0.1486 | 0.0869 |
| Tb927.7.6060 | 66.4724 | 21.6177 | 27.0891 | 13.9181 | 4.6746 | 0.4311 | 2.5972 | 1.6593 |

| | | | | | | | | |
|---|---|---|---|---|---|---|---|---|
| Tb927.7.6070 | 9.8478 | 19.2158 | 5.4178 | 1.1930 | 3.0051 | 2.5869 | 2.3492 | 1.0567 |
| Tb927.7.6080 | 12.3097 | 16.8138 | 21.6713 | 0.3977 | 0.6678 | 0.4311 | 5.0617 | 3.8675 |
| Tb927.7.6090 | 61.5486 | 88.8730 | 92.1031 | 119.2982 | 105.1784 | 110.3744 | -0.4672 | 0.6008 |
| Tb927.7.610 | 9.8478 | 40.8335 | 35.2159 | 283.9297 | 236.7350 | 291.0262 | -3.2433 | 16.6500 |
| Tb927.7.6100 | 27.0814 | 45.6375 | 75.8496 | 47.7193 | 38.3985 | 43.1150 | 0.1943 | 0.0994 |
| Tb927.7.6110 | 246.1942 | 36.0296 | 67.7228 | 106.9707 | 118.8683 | 110.3744 | 0.0589 | 0.0217 |
| Tb927.7.6180 | 118.1732 | 124.9025 | 148.9902 | 206.3859 | 220.0400 | 177.2026 | -0.6260 | 1.4591 |
| Tb927.7.6190 | 27.0814 | 38.4316 | 59.5961 | 42.9473 | 35.7273 | 60.7921 | -0.1615 | 0.0765 |
| Tb927.7.620 | 71.3963 | 33.6276 | 13.5446 | 27.0409 | 34.7256 | 23.7132 | 0.4771 | 0.2347 |
| Tb927.7.6210 | 307.7428 | 273.8248 | 222.1309 | 301.8244 | 387.3238 | 367.3397 | -0.3924 | 0.9257 |
| Tb927.7.6230 | 73.8583 | 69.6572 | 111.0655 | 89.4736 | 72.7902 | 78.0381 | 0.0784 | 0.0503 |
| Tb927.7.6250 | 398.8346 | 271.4228 | 514.6936 | 329.2630 | 452.4342 | 396.2267 | 0.0053 | 0.0048 |
| Tb927.7.6260 | 253.5800 | 213.7755 | 216.7131 | 189.2865 | 187.6517 | 159.9566 | 0.3493 | 0.6976 |
| Tb927.7.6280 | 137.8688 | 127.3045 | 138.1546 | 79.1345 | 98.8343 | 132.3630 | 0.3787 | 0.4582 |
| Tb927.7.630 | 160.0262 | 230.5893 | 254.6379 | 228.6549 | 227.7197 | 226.7848 | -0.0847 | 0.0919 |
| Tb927.7.6340 | 669.6483 | 715.7876 | 322.3607 | 593.7073 | 506.5260 | 470.8156 | 0.1228 | 0.1300 |
| Tb927.7.6350 | 76.3202 | 141.7163 | 86.6852 | 146.3391 | 163.6109 | 145.2975 | -0.5757 | 0.8829 |
| Tb927.7.6360 | 78.7821 | 79.2651 | 97.5209 | 75.9532 | 89.4851 | 78.9004 | 0.0613 | 0.0400 |
| Tb927.7.6370 | 2.4619 | 7.2059 | 2.7089 | 9.1462 | 3.3390 | 9.9164 | -0.8414 | 0.1903 |
| Tb927.7.6380 | 39.3911 | 36.0296 | 86.6852 | 112.9356 | 118.2005 | 84.5054 | -0.9729 | 1.2695 |
| Tb927.7.6390 | 56.6247 | 69.6572 | 16.2535 | 79.9298 | 67.1139 | 42.2527 | -0.4011 | 0.2270 |
| Tb927.7.6400 | 93.5538 | 206.5696 | 322.3607 | 247.7426 | 249.0892 | 200.4847 | -0.1677 | 0.1235 |
| Tb927.7.6450 | 2328.9972 | 1974.4209 | 2134.6238 | 1346.8765 | 1401.7114 | 1515.9229 | 0.5943 | 8.1458 |
| Tb927.7.6470 | 1445.1600 | 1330.6924 | 1126.9080 | 1595.8121 | 1485.5202 | 1479.7063 | -0.2235 | 0.9885 |
| Tb927.7.6540 | 19.6955 | 60.0493 | 32.5070 | 4.7719 | 5.6763 | 3.8803 | 2.9670 | 3.9083 |
| Tb927.7.6570 | 12.3097 | 24.0197 | 32.5070 | 52.4912 | 55.0935 | 47.8576 | -1.1841 | 1.1729 |
| Tb927.7.6600 | 22.1575 | 43.2355 | 29.7980 | 72.3742 | 56.7630 | 42.6838 | -0.8498 | 0.7524 |
| Tb927.7.6690 | 29.5433 | 40.8335 | 16.2535 | 31.8129 | 33.3900 | 46.1330 | -0.3519 | 0.1812 |
| Tb927.7.6720 | 460.3832 | 410.7372 | 398.2103 | 364.6548 | 394.6696 | 384.5857 | 0.1507 | 0.3289 |
| Tb927.7.6730 | 312.6666 | 213.7755 | 289.8537 | 297.8478 | 309.5251 | 257.3965 | -0.0853 | 0.1021 |
| Tb927.7.6740 | 167.4121 | 103.2848 | 138.1546 | 138.3859 | 162.9431 | 140.1237 | -0.1124 | 0.1021 |
| Tb927.7.6810 | 307.7428 | 321.8642 | 479.4777 | 327.6724 | 425.3883 | 271.6244 | 0.1107 | 0.1190 |
| Tb927.7.6830 | 164.9501 | 168.1380 | 127.3189 | 101.0058 | 125.8802 | 135.8122 | 0.3469 | 0.4813 |
| Tb927.7.6850 | 187.1076 | 184.9518 | 151.6992 | 116.1169 | 116.5310 | 140.5549 | 0.4919 | 0.9645 |
| Tb927.7.6855 | 145.2546 | 48.0394 | 105.6476 | 99.0175 | 103.1750 | 119.4285 | -0.1072 | 0.0636 |
| Tb927.7.6890 | 76.3202 | 112.8927 | 62.3050 | 110.5497 | 89.8190 | 100.4579 | -0.2525 | 0.2232 |
| Tb927.7.690 | 118.1732 | 136.9124 | 132.7368 | 35.7895 | 76.1292 | 63.8102 | 1.1403 | 2.1428 |
| Tb927.7.6900 | 2.4619 | 16.8138 | 2.7089 | 6.3626 | 0.6678 | 3.0180 | 1.1455 | 0.2486 |
| Tb927.7.6930 | 322.5144 | 333.8741 | 249.2200 | 222.6900 | 318.2065 | 259.5522 | 0.1794 | 0.2548 |
| Tb927.7.6950 | 59.0866 | 55.2454 | 10.8357 | 21.8713 | 11.3526 | 22.4198 | 1.1796 | 0.7847 |
| Tb927.7.6990 | 150.1785 | 199.3637 | 148.9902 | 209.1695 | 248.7553 | 218.5930 | -0.4385 | 0.8884 |
| Tb927.7.700 | 137.8688 | 64.8532 | 94.8120 | 58.0585 | 76.1292 | 61.6544 | 0.6018 | 0.6888 |
| Tb927.7.7020 | 2.4619 | 9.6079 | 5.4178 | 8.3509 | 4.0068 | 5.6049 | -0.0325 | 0.0057 |
| Tb927.7.7040 | 164.9501 | 108.0887 | 170.6615 | 171.7894 | 285.4843 | 198.3289 | -0.5669 | 0.9160 |
| Tb927.7.7070 | 438.2257 | 410.7372 | 487.6044 | 352.3273 | 395.0035 | 439.7728 | 0.1699 | 0.3492 |
| Tb927.7.7090 | 4.9239 | 16.8138 | 54.1783 | 36.9824 | 35.7273 | 25.4378 | -0.3853 | 0.1381 |
| Tb927.7.710 | 1174.3464 | 1145.7406 | 1319.2409 | 1008.8650 | 896.5210 | 992.9381 | 0.3277 | 1.9679 |
| Tb927.7.7100 | 11795.1646 | 11774.4662 | 11651.0368 | 7119.3182 | 7099.0436 | 7226.5027 | 0.7159 | 46.7535 |
| Tb927.7.7110 | 66.4724 | 50.4414 | 94.8120 | 153.0993 | 135.5633 | 122.0154 | -0.9636 | 1.8688 |
| Tb927.7.7130 | 248.6562 | 232.9913 | 208.5863 | 336.4209 | 399.0103 | 410.0235 | -0.7291 | 3.1745 |
| Tb927.7.7140 | 571.1706 | 703.7778 | 609.5055 | 866.5025 | 933.2499 | 970.9495 | -0.5552 | 4.0002 |
| Tb927.7.7150 | 103.4016 | 57.6473 | 102.9387 | 108.5614 | 98.1665 | 137.5368 | -0.3858 | 0.3997 |
| Tb927.7.7170 | 288.0472 | 247.4031 | 241.0933 | 248.5379 | 259.7740 | 190.9994 | 0.1509 | 0.2042 |
| Tb927.7.7180 | 588.4042 | 362.6978 | 428.0083 | 385.3331 | 430.7307 | 457.8811 | 0.1147 | 0.1621 |
| Tb927.7.7190 | 132.9449 | 64.8532 | 46.0515 | 54.0818 | 73.1241 | 104.3383 | 0.0790 | 0.0356 |
| Tb927.7.7220 | 246.1942 | 281.0307 | 235.6755 | 120.8888 | 146.2481 | 170.3042 | 0.8041 | 2.6522 |
| Tb927.7.7230 | 219.1128 | 295.4425 | 200.4596 | 179.7426 | 261.7774 | 246.6177 | 0.0573 | 0.0515 |
| Tb927.7.7240 | 56.6247 | 45.6375 | 8.1267 | 34.1988 | 51.4206 | 32.7674 | -0.0931 | 0.0295 |
| Tb927.7.7250 | 7.3858 | 40.8335 | 37.9248 | 35.3918 | 50.0850 | 16.3837 | -0.2464 | 0.0835 |
| Tb927.7.7270 | 487.4645 | 451.5707 | 614.9234 | 546.3857 | 625.7282 | 624.3050 | -0.2119 | 0.5147 |
| Tb927.7.7280 | 2.4619 | 19.2158 | 8.1267 | 67.6023 | 109.8530 | 47.8576 | -2.9087 | 3.8426 |
| Tb927.7.730 | 115.7113 | 196.9617 | 254.6379 | 181.3332 | 177.6347 | 215.1438 | -0.0202 | 0.0143 |
| Tb927.7.7300 | 145.2546 | 153.7262 | 165.2437 | 221.8946 | 219.3722 | 222.4733 | -0.5171 | 1.3093 |
| Tb927.7.7330 | 140.3307 | 182.5499 | 232.9666 | 153.0993 | 138.9023 | 172.8911 | 0.2554 | 0.3280 |
| Tb927.7.7340 | 196.9554 | 62.4513 | 102.9387 | 135.6023 | 145.2464 | 105.6317 | -0.0934 | 0.0532 |
| Tb927.7.7350 | 66.4724 | 86.4710 | 51.4694 | 104.5847 | 94.8275 | 125.4646 | -0.6620 | 0.9066 |
| Tb927.7.7360 | 64.0105 | 108.0887 | 35.2159 | 192.8654 | 249.4231 | 225.4914 | -1.6772 | 4.9540 |
| Tb927.7.7380 | 44.3150 | 26.4217 | 40.6337 | 73.1696 | 63.1071 | 50.8757 | -0.7525 | 0.7282 |
| Tb927.7.7390 | 145.2546 | 144.1183 | 119.1922 | 116.9122 | 151.2566 | 132.7942 | 0.0285 | 0.0208 |
| Tb927.7.740 | 177.2598 | 285.8347 | 143.5724 | 315.7425 | 253.4299 | 268.6064 | -0.4611 | 0.7787 |

| | | | | | | | | |
|---|---|---|---|---|---|---|---|---|
| Tb927.7.7410 | 452.9973 | 535.6397 | 517.4025 | 519.3448 | 520.8837 | 494.0977 | -0.0272 | 0.0407 |
| Tb927.7.7430 | 14.7717 | 24.0197 | 29.7980 | 13.9181 | 19.3662 | 10.7787 | 0.6307 | 0.3015 |
| Tb927.7.7450 | 88.6299 | 153.7262 | 140.8635 | 144.7485 | 171.2906 | 162.9746 | -0.3229 | 0.4100 |
| Tb927.7.7475 | 83.7060 | 45.6375 | 29.7980 | 52.4912 | 28.7154 | 46.1330 | 0.3279 | 0.1822 |
| Tb927.7.7490 | 19.6955 | 14.4118 | 21.6713 | 337.2162 | 409.0273 | 391.9152 | -4.3595 | 29.6772 |
| Tb927.7.7497 | 179.7218 | 134.5104 | 138.1546 | 117.7075 | 112.8581 | 111.6678 | 0.4034 | 0.6515 |
| Tb927.7.750 | 228.9606 | 288.2366 | 232.9666 | 233.0291 | 241.7435 | 257.8276 | 0.0360 | 0.0382 |
| Tb927.7.7500 | 140.3307 | 180.1479 | 124.6100 | 168.6081 | 146.2481 | 119.4285 | 0.0379 | 0.0273 |
| Tb927.7.7510 | 566.2467 | 437.1589 | 769.3314 | 518.5495 | 534.9075 | 430.7187 | 0.2534 | 0.4681 |
| Tb927.7.7520 | 231.4226 | 348.2859 | 303.3983 | 589.7307 | 593.6738 | 345.3510 | -0.7921 | 2.2643 |
| Tb927.7.7530 | 238.8084 | 336.2761 | 249.2200 | 590.5260 | 579.6500 | 328.9673 | -0.8621 | 2.5289 |
| Tb927.7.7550 | 2.4619 | 14.4118 | 10.8357 | 0.7953 | 1.6695 | 2.1557 | 2.5860 | 0.9920 |
| Tb927.7.760 | 241.2703 | 245.0011 | 270.8913 | 143.1578 | 142.9091 | 136.2434 | 0.8408 | 3.6759 |
| Tb927.7.820 | 723.8110 | 569.2673 | 709.7353 | 445.3799 | 497.5107 | 466.5041 | 0.5055 | 2.6456 |
| Tb927.7.840 | 12.3097 | 16.8138 | 5.4178 | 31.0175 | 19.0323 | 39.6658 | -1.3614 | 0.8418 |
| Tb927.7.850 | 14.7717 | 9.6079 | 8.1267 | 0.3977 | 1.6695 | 3.4492 | 2.5706 | 1.0738 |
| Tb927.7.880 | 7.3858 | 19.2158 | 27.0891 | 46.9240 | 45.4104 | 17.6771 | -1.0447 | 0.6003 |
| Tb927.7.900 | 81.2441 | 62.4513 | 27.0891 | 29.4269 | 24.7086 | 40.9592 | 0.8528 | 0.7146 |
| Tb927.7.910 | 12.3097 | 40.8335 | 8.1267 | 28.2339 | 14.3577 | 21.5575 | -0.0539 | 0.0143 |
| Tb927.7.970 | 7.3858 | 57.6473 | 29.7980 | 44.9357 | 59.1003 | 37.0789 | -0.5713 | 0.2914 |
| Tb927.7.980 | 12.3097 | 45.6375 | 65.0139 | 26.2456 | 41.0697 | 34.0608 | 0.2716 | 0.1147 |
| Tb927.8.1000 | 184.6457 | 86.4710 | 105.6476 | 144.7485 | 84.4766 | 141.8483 | 0.0239 | 0.0133 |
| Tb927.8.1010 | 561.3228 | 353.0899 | 333.1964 | 338.0115 | 347.5897 | 311.7213 | 0.3242 | 0.6220 |
| Tb927.8.1020 | 615.4855 | 477.9924 | 568.8718 | 379.7659 | 578.6483 | 456.5877 | 0.2312 | 0.4428 |
| Tb927.8.1040 | 98.4777 | 156.1282 | 92.1031 | 133.6140 | 85.1444 | 106.4940 | 0.0965 | 0.0657 |
| Tb927.8.1060 | 354.5197 | 360.2958 | 373.8301 | 272.3975 | 314.8675 | 266.0195 | 0.3501 | 1.0036 |
| Tb927.8.1120 | 56.6247 | 84.0690 | 70.4318 | 56.8655 | 77.7987 | 55.6183 | 0.1489 | 0.0969 |
| Tb927.8.1150 | 96.0157 | 124.9025 | 130.0278 | 101.0058 | 100.1699 | 102.1825 | 0.2088 | 0.2217 |
| Tb927.8.1210 | 19.6955 | 16.8138 | 5.4178 | 29.8245 | 42.7392 | 26.3001 | -1.2256 | 0.8057 |
| Tb927.8.1240 | 169.8740 | 141.7163 | 232.9666 | 150.3157 | 174.9635 | 130.2073 | 0.2526 | 0.3075 |
| Tb927.8.1250 | 103.4016 | 62.4513 | 83.9763 | 8.3509 | 10.3509 | 10.3476 | 3.1028 | 10.3656 |
| Tb927.8.1260 | 86.1680 | 98.4808 | 203.1685 | 73.9649 | 57.7647 | 102.1825 | 0.7260 | 0.8315 |
| Tb927.8.1270 | 169.8740 | 163.3341 | 162.5348 | 161.8479 | 186.9839 | 146.5909 | 0.0000 | 0.0000 |
| Tb927.8.1280 | 1238.3569 | 1167.3583 | 1243.3913 | 817.1926 | 758.9542 | 763.1352 | 0.6412 | 8.6277 |
| Tb927.8.1290 | 17.2336 | 43.2355 | 48.7604 | 36.9824 | 44.7426 | 18.9706 | 0.1114 | 0.0390 |
| Tb927.8.130 | 2.4619 | 9.6079 | 13.5446 | 1.1930 | 2.0034 | 0.8623 | 2.6383 | 0.9767 |
| Tb927.8.1305 | 206.8031 | 266.6189 | 330.4874 | 250.1285 | 221.0417 | 228.9406 | 0.1968 | 0.2895 |
| Tb927.8.1320 | 140.3307 | 235.3932 | 70.4318 | 248.1402 | 271.1266 | 246.1866 | -0.7727 | 1.2165 |
| Tb927.8.1380 | 19.6955 | 38.4316 | 83.9763 | 38.9707 | 13.6899 | 12.5033 | 1.1195 | 0.6841 |
| Tb927.8.1420 | 56.6247 | 103.2848 | 100.2298 | 53.2865 | 64.4427 | 69.8463 | 0.4706 | 0.4738 |
| Tb927.8.1440 | 4.9239 | 4.8039 | 10.8357 | 10.3392 | 24.0408 | 26.3001 | -1.5763 | 0.7486 |
| Tb927.8.1460 | 984.7768 | 823.8764 | 758.4958 | 679.6020 | 754.9474 | 698.8939 | 0.2678 | 0.9876 |
| Tb927.8.1490 | 49.2388 | 2.4020 | 18.9624 | 67.2046 | 19.0323 | 45.7019 | -0.9013 | 0.3927 |
| Tb927.8.1500 | 34.4672 | 57.6473 | 24.3802 | 57.2631 | 19.0323 | 64.6725 | -0.2673 | 0.1111 |
| Tb927.8.1530 | 64.0105 | 146.5203 | 135.4457 | 40.1637 | 43.4070 | 75.8824 | 1.1187 | 1.5646 |
| Tb927.8.1540 | 1002.0104 | 862.3079 | 1032.0960 | 929.3329 | 896.1871 | 857.9882 | 0.1089 | 0.3110 |
| Tb927.8.1550 | 216.6509 | 151.3242 | 140.8635 | 149.5204 | 107.8496 | 115.9793 | 0.4488 | 0.6703 |
| Tb927.8.1570 | 100.9396 | 115.2947 | 78.5585 | 75.9532 | 84.1427 | 89.6792 | 0.2430 | 0.2348 |
| Tb927.8.1600 | 465.3071 | 667.7482 | 444.2618 | 386.1285 | 409.3612 | 461.7615 | 0.3294 | 0.7983 |
| Tb927.8.1670 | 216.6509 | 232.9913 | 214.0042 | 249.7309 | 249.0892 | 268.1752 | -0.2077 | 0.3738 |
| Tb927.8.1700 | 667.1863 | 670.1502 | 517.4025 | 551.1576 | 467.7936 | 543.6800 | 0.2497 | 0.6851 |
| Tb927.8.1710 | 418.5302 | 341.0800 | 463.2242 | 269.2162 | 332.2303 | 229.8029 | 0.5540 | 1.6123 |
| Tb927.8.1730 | 2.4619 | 7.2059 | 5.4178 | 19.4854 | 24.0408 | 10.3476 | -1.8377 | 0.8404 |
| Tb927.8.1740 | 204.3412 | 199.3637 | 170.6615 | 144.3508 | 159.2702 | 148.7467 | 0.3459 | 0.6385 |
| Tb927.8.1780 | 209.2651 | 194.5597 | 306.1072 | 678.4090 | 583.6568 | 540.6619 | -1.3496 | 9.7718 |
| Tb927.8.1810 | 430.8399 | 341.0800 | 417.1727 | 370.2220 | 269.7910 | 339.7461 | 0.2792 | 0.5758 |
| Tb927.8.1860 | 1159.5747 | 1095.2992 | 1365.2924 | 1127.3679 | 1102.8710 | 1013.6333 | 0.1566 | 0.5198 |
| Tb927.8.1880 | 76.3202 | 79.2651 | 54.1783 | 48.5146 | 70.4529 | 99.5956 | -0.0550 | 0.0263 |
| Tb927.8.1910 | 160.0262 | 127.3045 | 108.3565 | 129.2397 | 112.5242 | 97.0087 | 0.2260 | 0.2395 |
| Tb927.8.1945 | 128.0210 | 88.8730 | 127.3189 | 58.4561 | 59.7681 | 25.8690 | 1.2521 | 2.0209 |
| Tb927.8.1990 | 78.7821 | 79.2651 | 48.7604 | 102.1988 | 124.5446 | 154.3516 | -0.8757 | 1.4402 |
| Tb927.8.2000 | 268.3517 | 367.5017 | 254.6379 | 241.3800 | 227.3858 | 300.5114 | 0.2141 | 0.3230 |
| Tb927.8.2010 | 88.6299 | 98.4808 | 13.5446 | 93.4502 | 73.1241 | 96.5776 | -0.3829 | 0.2154 |
| Tb927.8.2020 | 103.4016 | 122.5006 | 165.2437 | 75.5555 | 48.7494 | 100.0268 | 0.8020 | 1.1295 |
| Tb927.8.2030 | 46.7769 | 12.0099 | 8.1267 | 44.1403 | 36.3951 | 57.3429 | -1.0344 | 0.6475 |
| Tb927.8.2050 | 78.7821 | 57.6473 | 81.2674 | 118.9005 | 131.8904 | 127.6204 | -0.8013 | 1.5102 |
| Tb927.8.2070 | 7.3858 | 45.6375 | 59.5961 | 7.5556 | 1.0017 | 6.0361 | 2.9555 | 2.2981 |
| Tb927.8.2080 | 9.8478 | 4.8039 | 5.4178 | 44.1403 | 36.7290 | 42.6838 | -2.6181 | 2.6456 |
| Tb927.8.2100 | 36.9291 | 67.2552 | 108.3565 | 61.2397 | 122.5412 | 53.0314 | -0.1630 | 0.0784 |
| Tb927.8.2120 | 103.4016 | 76.8631 | 97.5209 | 112.9356 | 108.1835 | 87.9546 | -0.1563 | 0.1309 |

| | | | | | | | | |
|---|---|---|---|---|---|---|---|---|
| Tb927.8.2140 | 211.7270 | 285.8347 | 219.4220 | 229.8478 | 180.3059 | 291.0262 | 0.0348 | 0.0274 |
| Tb927.8.2170 | 32.0052 | 81.6670 | 65.0139 | 91.8596 | 70.4529 | 79.3316 | -0.4350 | 0.3624 |
| Tb927.8.2230 | 349.5958 | 386.7175 | 316.9429 | 341.5905 | 352.5982 | 356.1298 | 0.0060 | 0.0073 |
| Tb927.8.2260 | 14.7717 | 12.0099 | 10.8357 | 39.7661 | 29.0493 | 46.9953 | -1.6178 | 1.4156 |
| Tb927.8.2280 | 17.2336 | 16.8138 | 8.1267 | 36.9824 | 38.7324 | 38.3723 | -1.4246 | 1.2225 |
| Tb927.8.2310 | 228.9606 | 331.4721 | 333.1964 | 107.3684 | 147.9176 | 144.4352 | 1.1594 | 4.8974 |
| Tb927.8.2330 | 140.3307 | 141.7163 | 138.1546 | 128.0467 | 86.8139 | 102.6137 | 0.4057 | 0.5656 |
| Tb927.8.2350 | 251.1181 | 369.9037 | 403.6281 | 294.6665 | 327.8896 | 237.9947 | 0.2495 | 0.3880 |
| Tb927.8.2390 | 398.8346 | 439.5609 | 549.9094 | 264.4443 | 349.2592 | 235.4078 | 0.7064 | 2.4910 |
| Tb927.8.2395 | 172.3359 | 230.5893 | 281.7270 | 291.8829 | 218.3705 | 244.8931 | -0.1437 | 0.1668 |
| Tb927.8.2400 | 448.0735 | 514.0220 | 387.3746 | 257.2864 | 251.7604 | 286.7147 | 0.7646 | 4.1873 |
| Tb927.8.2410 | 51.7008 | 36.0296 | 46.0515 | 112.9356 | 96.4970 | 103.4760 | -1.2274 | 2.4573 |
| Tb927.8.2420 | 381.6010 | 314.6583 | 257.3468 | 356.3039 | 281.1436 | 319.4820 | -0.0023 | 0.0024 |
| Tb927.8.2430 | 420.9921 | 288.2366 | 428.0083 | 418.3390 | 421.7154 | 367.7708 | -0.0894 | 0.1211 |
| Tb927.8.2440 | 9.8478 | 57.6473 | 10.8357 | 28.2339 | 38.0646 | 29.7493 | -0.2848 | 0.0974 |
| Tb927.8.2450 | 312.6666 | 367.5017 | 297.9805 | 203.9999 | 233.3960 | 226.3537 | 0.5607 | 1.9917 |
| Tb927.8.2460 | 273.2756 | 333.8741 | 308.8161 | 153.0993 | 207.6857 | 197.4666 | 0.7140 | 2.4642 |
| Tb927.8.2470 | 147.7165 | 220.9814 | 111.0655 | 205.5905 | 126.5480 | 161.2500 | -0.0357 | 0.0223 |
| Tb927.8.2490 | 86.1680 | 62.4513 | 83.9763 | 130.4327 | 75.7953 | 126.3269 | -0.5162 | 0.5616 |
| Tb927.8.2500 | 93.5538 | 127.3045 | 40.6337 | 128.8420 | 121.5395 | 96.1464 | -0.3992 | 0.3448 |
| Tb927.8.2510 | 46.7769 | 76.8631 | 51.4694 | 18.2924 | 22.7052 | 9.0541 | 1.8028 | 2.4520 |
| Tb927.8.2520 | 433.3018 | 521.2279 | 455.0975 | 516.5612 | 510.1989 | 532.4701 | -0.1444 | 0.3419 |
| Tb927.8.2540 | 588.4042 | 598.0910 | 587.8342 | 540.0231 | 557.9466 | 522.5536 | 0.1306 | 0.3491 |
| Tb927.8.2560 | 7.3858 | 4.8039 | 2.7089 | 3.9766 | 4.3407 | 2.5869 | 0.4549 | 0.0824 |
| Tb927.8.2570 | 283.1233 | 127.3045 | 162.5348 | 217.5204 | 180.3059 | 255.2407 | -0.1875 | 0.1731 |
| Tb927.8.2600 | 98.4777 | 168.1380 | 138.1546 | 47.3216 | 70.4529 | 81.9185 | 1.0201 | 1.8892 |
| Tb927.8.2610 | 110.7874 | 72.0592 | 151.6992 | 279.5554 | 251.7604 | 260.4145 | -1.2504 | 4.4746 |
| Tb927.8.2650 | 416.0682 | 367.5017 | 376.5390 | 431.8594 | 404.3527 | 409.5924 | -0.1025 | 0.1942 |
| Tb927.8.2670 | 71.3963 | 48.0394 | 86.6852 | 132.0233 | 117.8666 | 134.9499 | -0.9067 | 1.6956 |
| Tb927.8.2685 | 384.0630 | 343.4820 | 371.1211 | 500.6547 | 466.4580 | 469.0910 | -0.3869 | 1.4975 |
| Tb927.8.2690 | 12.3097 | 14.4118 | 2.7089 | 7.9532 | 7.6797 | 2.1557 | 0.7327 | 0.1915 |
| Tb927.8.2700 | 24.6194 | 33.6276 | 46.0515 | 24.6550 | 32.7222 | 22.4198 | 0.3791 | 0.2063 |
| Tb927.8.2720 | 164.9501 | 189.7558 | 56.8872 | 94.6432 | 83.1410 | 161.6812 | 0.2835 | 0.1903 |
| Tb927.8.2730 | 162.4882 | 184.9518 | 235.6755 | 360.6782 | 369.9610 | 328.1050 | -0.8648 | 3.8254 |
| Tb927.8.2740 | 12.3097 | 4.8039 | 5.4178 | 294.6665 | 266.7859 | 222.4733 | -5.1138 | 18.5093 |
| Tb927.8.2750 | 233.8845 | 235.3932 | 167.9526 | 186.5028 | 210.3569 | 167.2861 | 0.1780 | 0.2299 |
| Tb927.8.2810 | 445.6115 | 497.2082 | 582.4164 | 432.6548 | 459.7800 | 451.8450 | 0.1801 | 0.4307 |
| Tb927.8.2820 | 76.3202 | 21.6177 | 13.5446 | 55.6725 | 76.1292 | 31.4739 | -0.5465 | 0.2642 |
| Tb927.8.2840 | 253.5800 | 228.1873 | 276.3092 | 156.2806 | 173.6279 | 183.6698 | 0.5603 | 1.6393 |
| Tb927.8.2850 | 270.8136 | 240.1972 | 251.9290 | 316.9355 | 292.8301 | 296.6311 | -0.2485 | 0.5331 |
| Tb927.8.2860 | 81.2441 | 52.8434 | 135.4457 | 77.5438 | 119.2022 | 60.3610 | 0.0605 | 0.0276 |
| Tb927.8.2870 | 24.6194 | 57.6473 | 78.5585 | 21.8713 | 34.0578 | 37.0789 | 0.7854 | 0.5920 |
| Tb927.8.2890 | 494.8504 | 312.2563 | 276.3092 | 169.4034 | 142.9091 | 184.9633 | 1.1259 | 4.3888 |
| Tb927.8.2910 | 93.5538 | 76.8631 | 148.9902 | 75.9532 | 79.4682 | 131.0696 | 0.1533 | 0.1006 |
| Tb927.8.2920 | 29.5433 | 55.2454 | 35.2159 | 70.7836 | 58.4325 | 42.6838 | -0.5156 | 0.3820 |
| Tb927.8.2930 | 36.9291 | 84.0690 | 27.0891 | 74.3625 | 59.4342 | 54.3249 | -0.3371 | 0.2032 |
| Tb927.8.2940 | 61.5486 | 88.8730 | 70.4318 | 76.3508 | 55.4274 | 49.5822 | 0.2855 | 0.2230 |
| Tb927.8.2970 | 125.5590 | 108.0887 | 151.6992 | 269.6139 | 211.3586 | 216.8684 | -0.8604 | 2.5515 |
| Tb927.8.2990 | 66.4724 | 62.4513 | 130.0278 | 104.9824 | 67.4478 | 71.1397 | 0.0822 | 0.0439 |
| Tb927.8.3010 | 56.6247 | 74.4611 | 67.7228 | 117.3099 | 69.1173 | 66.8282 | -0.3488 | 0.2813 |
| Tb927.8.3040 | 100.9396 | 81.6670 | 56.8872 | 79.1345 | 46.7460 | 62.0856 | 0.3545 | 0.2881 |
| Tb927.8.3050 | 199.4173 | 146.5203 | 211.2953 | 145.9415 | 131.2226 | 171.1665 | 0.3123 | 0.4540 |
| Tb927.8.3060 | 322.5144 | 194.5597 | 203.1685 | 260.8654 | 251.0926 | 322.5001 | -0.2106 | 0.2735 |
| Tb927.8.3080 | 100.9396 | 12.0099 | 32.5070 | 38.1754 | 51.7545 | 61.6544 | -0.0581 | 0.0174 |
| Tb927.8.3090 | 7.3858 | 105.6868 | 116.4833 | 77.1462 | 66.1122 | 75.8824 | 0.0648 | 0.0206 |
| Tb927.8.3100 | 29.5433 | 91.2749 | 2.7089 | 54.4795 | 40.7358 | 32.3362 | -0.0380 | 0.0102 |
| Tb927.8.3120 | 17.2336 | 31.2256 | 21.6713 | 8.7485 | 14.3577 | 1.7246 | 1.4907 | 0.7386 |
| Tb927.8.3190 | 100.9396 | 81.6670 | 94.8120 | 210.7601 | 185.9822 | 160.8189 | -1.0085 | 2.8918 |
| Tb927.8.3200 | 256.0420 | 321.8642 | 306.1072 | 257.2864 | 261.4435 | 279.8163 | 0.1467 | 0.2432 |
| Tb927.8.3210 | 61.5486 | 96.0789 | 40.6337 | 13.9181 | 40.4019 | 38.8035 | 1.0933 | 0.9601 |
| Tb927.8.3220 | 1952.3201 | 2027.2643 | 2164.4219 | 1574.3384 | 1723.5908 | 1641.3875 | 0.3141 | 2.8234 |
| Tb927.8.3240 | 66.4724 | 91.2749 | 94.8120 | 28.2339 | 33.0561 | 50.4445 | 1.1777 | 1.8291 |
| Tb927.8.3270 | 34.4672 | 19.2158 | 13.5446 | 40.5614 | 34.3917 | 24.5755 | -0.5607 | 0.2988 |
| Tb927.8.3290 | 32.0052 | 38.4316 | 5.4178 | 0.3977 | 4.0068 | 0.8623 | 3.8227 | 2.7004 |
| Tb927.8.3300 | 780.4356 | 449.1687 | 658.2660 | 500.6547 | 488.8293 | 500.5650 | 0.3406 | 0.8304 |
| Tb927.8.3320 | 4.9239 | 7.2059 | 27.0891 | 9.1462 | 3.0051 | 7.7607 | 0.9687 | 0.3083 |
| Tb927.8.3330 | 91.0919 | 98.4808 | 83.9763 | 62.4327 | 68.7834 | 97.8710 | 0.2587 | 0.2240 |
| Tb927.8.3340 | 430.8399 | 607.6989 | 465.9331 | 439.4150 | 494.8395 | 419.5088 | 0.1531 | 0.2838 |
| Tb927.8.3370 | 233.8845 | 372.3056 | 251.9290 | 260.8654 | 194.6636 | 291.8885 | 0.2020 | 0.2488 |
| Tb927.8.3380 | 105.8635 | 201.7656 | 135.4457 | 113.3333 | 100.8377 | 111.2367 | 0.4478 | 0.6021 |

| | | | | | | | | |
| --- | --- | --- | --- | --- | --- | --- | --- | --- |
| Tb927.8.3390 | 140.3307 | 88.8730 | 140.8635 | 60.4444 | 56.4291 | 91.8349 | 0.8261 | 1.2790 |
| Tb927.8.3420 | 4.9239 | 12.0099 | 21.6713 | 15.9064 | 8.0136 | 5.6049 | 0.3770 | 0.0990 |
| Tb927.8.3440 | 201.8793 | 192.1578 | 102.9387 | 100.2105 | 114.5276 | 135.3811 | 0.5100 | 0.7142 |
| Tb927.8.3450 | 12.3097 | 12.0099 | 13.5446 | 61.2397 | 68.1156 | 41.8215 | -2.1801 | 2.8522 |
| Tb927.8.3460 | 91.0919 | 93.6769 | 24.3802 | 63.2280 | 76.4631 | 78.4693 | -0.0532 | 0.0227 |
| Tb927.8.3470 | 152.6404 | 129.7065 | 124.6100 | 357.4969 | 323.5489 | 274.2113 | -1.2300 | 6.2435 |
| Tb927.8.3480 | 324.9764 | 223.3834 | 222.1309 | 137.9882 | 159.2702 | 126.3269 | 0.8631 | 2.7765 |
| Tb927.8.3490 | 933.0761 | 1061.6716 | 942.7019 | 184.1169 | 224.7146 | 213.8503 | 2.2377 | 56.9870 |
| Tb927.8.3520 | 98.4777 | 124.9025 | 65.0139 | 211.9531 | 196.3331 | 188.4125 | -1.0418 | 2.8853 |
| Tb927.8.3521 | 14.7717 | 14.4118 | 27.0891 | 18.6900 | 27.3798 | 9.9164 | -0.0039 | 0.0009 |
| Tb927.8.3530 | 46.7769 | 38.4316 | 10.8357 | 62.8304 | 31.0527 | 38.8035 | -0.4561 | 0.2286 |
| Tb927.8.3550 | 617.9475 | 696.5718 | 788.2938 | 497.4734 | 487.4937 | 566.5309 | 0.4378 | 2.0269 |
| Tb927.8.3560 | 576.0945 | 480.3944 | 503.8579 | 444.5846 | 384.3187 | 435.8925 | 0.3037 | 0.9716 |
| Tb927.8.3570 | 110.7874 | 129.7065 | 73.1407 | 115.3216 | 66.4461 | 90.1103 | 0.2115 | 0.1618 |
| Tb927.8.3610 | 347.1338 | 357.8938 | 428.0083 | 314.9472 | 273.7978 | 301.3737 | 0.3466 | 0.9735 |
| Tb927.8.3690 | 477.6168 | 362.6978 | 419.8816 | 353.5203 | 385.9882 | 407.4366 | 0.1355 | 0.2479 |
| Tb927.8.3700 | 83.7060 | 91.2749 | 135.4457 | 40.5614 | 52.7562 | 29.7493 | 1.3280 | 2.5242 |
| Tb927.8.3720 | 19.6955 | 31.2256 | 16.2535 | 21.0760 | 17.6967 | 5.1738 | 0.6134 | 0.2405 |
| Tb927.8.3730 | 19.6955 | 38.4316 | 59.5961 | 7.5556 | 1.0017 | 1.2934 | 3.5827 | 3.5353 |
| Tb927.8.3740 | 32.0052 | 74.4611 | 48.7604 | 45.3333 | 50.4189 | 58.2052 | 0.0147 | 0.0068 |
| Tb927.8.3770 | 44.3150 | 62.4513 | 119.1922 | 54.4795 | 95.1614 | 103.9071 | -0.1728 | 0.0944 |
| Tb927.8.3800 | 91.0919 | 72.0592 | 121.9011 | 126.0584 | 126.2141 | 120.2908 | -0.3922 | 0.4882 |
| Tb927.8.3810 | 9.8478 | 19.2158 | 18.9624 | 34.5965 | 15.0255 | 28.0247 | -0.6934 | 0.3265 |
| Tb927.8.3830 | 17.2336 | 69.6572 | 102.9387 | 32.6082 | 32.3883 | 15.0902 | 1.2389 | 0.9645 |
| Tb927.8.3880 | 59.0866 | 21.6177 | 8.1267 | 11.9298 | 17.3628 | 27.5936 | 0.6506 | 0.2689 |
| Tb927.8.3930 | 2400.3935 | 2428.3936 | 2172.5486 | 388.1168 | 451.4325 | 539.7996 | 2.3446 | 74.7257 |
| Tb927.8.3940 | 105.8635 | 26.4217 | 16.2535 | 104.1871 | 78.4665 | 76.7447 | -0.7990 | 0.5378 |
| Tb927.8.3960 | 41.8530 | 28.8237 | 24.3802 | 8.3509 | 6.0102 | 7.3295 | 2.1371 | 2.3796 |
| Tb927.8.3970 | 317.5905 | 220.9814 | 211.2953 | 377.3799 | 377.9746 | 336.2969 | -0.5403 | 1.5646 |
| Tb927.8.3990 | 268.3517 | 175.3439 | 148.9902 | 208.7718 | 262.1113 | 275.0736 | -0.3293 | 0.4706 |
| Tb927.8.4010 | 238.8084 | 247.4031 | 219.4220 | 233.4268 | 257.7706 | 229.3717 | -0.0295 | 0.0299 |
| Tb927.8.4030 | 2.4619 | 16.8138 | 10.8357 | 9.1462 | 11.0187 | 6.0361 | 0.1994 | 0.0423 |
| Tb927.8.4040 | 2.4619 | 19.2158 | 24.3802 | 10.3392 | 2.3373 | 6.4672 | 1.2660 | 0.4471 |
| Tb927.8.4050 | 49.2388 | 2.4020 | 2.7089 | 15.9064 | 16.3611 | 7.3295 | 0.4603 | 0.1077 |
| Tb927.8.4060 | 204.3412 | 245.0011 | 197.7507 | 217.1227 | 247.0859 | 249.2046 | -0.1390 | 0.1942 |
| Tb927.8.4090 | 7.3858 | 21.6177 | 18.9624 | 10.7368 | 4.0068 | 7.3295 | 1.1225 | 0.4722 |
| Tb927.8.4110 | 206.8031 | 245.0011 | 200.4596 | 239.3917 | 250.4248 | 233.2521 | -0.1472 | 0.2188 |
| Tb927.8.4130 | 2.4619 | 9.6079 | 8.1267 | 9.1462 | 10.0170 | 12.0722 | -0.6304 | 0.1745 |
| Tb927.8.4140 | 285.5853 | 208.9716 | 216.7131 | 215.9297 | 210.3569 | 192.2928 | 0.2019 | 0.3093 |
| Tb927.8.4150 | 83.7060 | 136.9124 | 37.9248 | 246.9473 | 229.7231 | 294.0442 | -1.5659 | 4.1825 |
| Tb927.8.4160 | 100.9396 | 76.8631 | 181.4972 | 72.3742 | 83.1410 | 81.9185 | 0.5913 | 0.6988 |
| Tb927.8.4175 | 73.8583 | 86.4710 | 127.3189 | 141.1695 | 125.8802 | 122.4466 | -0.4431 | 0.5745 |
| Tb927.8.4180 | 96.0157 | 43.2355 | 37.9248 | 112.1403 | 107.5157 | 127.6204 | -0.9660 | 1.3588 |
| Tb927.8.4190 | 17.2336 | 28.8237 | 35.2159 | 15.9064 | 24.7086 | 21.1263 | 0.3909 | 0.1837 |
| Tb927.8.4200 | 620.4094 | 720.5916 | 666.3927 | 410.7834 | 348.5914 | 431.5810 | 0.7544 | 5.5145 |
| Tb927.8.4210 | 238.8084 | 317.0603 | 330.4874 | 656.9354 | 641.7554 | 689.4086 | -1.1670 | 11.1703 |
| Tb927.8.4220 | 231.4226 | 254.6090 | 297.9805 | 158.6666 | 105.5123 | 173.7534 | 0.8407 | 2.3092 |
| Tb927.8.4290 | 51.7008 | 72.0592 | 81.2674 | 103.7894 | 111.1886 | 97.8710 | -0.6134 | 0.8495 |
| Tb927.8.4330 | 187.1076 | 172.9420 | 249.2200 | 1083.2276 | 982.3332 | 1017.0825 | -2.3452 | 46.3009 |
| Tb927.8.4340 | 93.5538 | 72.0592 | 65.0139 | 23.0643 | 30.7188 | 45.7019 | 1.2167 | 1.7304 |
| Tb927.8.4350 | 29.5433 | 33.6276 | 21.6713 | 81.9181 | 71.7885 | 75.0201 | -1.4239 | 2.2922 |
| Tb927.8.4380 | 302.8189 | 439.5609 | 322.3607 | 341.9881 | 328.5574 | 320.3443 | 0.1055 | 0.1518 |
| Tb927.8.4390 | 654.8766 | 564.4634 | 395.5014 | 377.3799 | 389.3272 | 438.9106 | 0.4242 | 1.1604 |
| Tb927.8.4440 | 536.7034 | 434.7569 | 582.4164 | 560.3038 | 515.8752 | 525.5717 | -0.0458 | 0.0698 |
| Tb927.8.4460 | 315.1286 | 285.8347 | 249.2200 | 215.1344 | 249.0892 | 232.8209 | 0.2878 | 0.6017 |
| Tb927.8.4470 | 135.4068 | 79.2651 | 75.8496 | 96.2339 | 127.8836 | 82.7808 | -0.0784 | 0.0475 |
| Tb927.8.4480 | 54.1627 | 67.2552 | 56.8872 | 53.6842 | 27.0459 | 53.0314 | 0.4184 | 0.2980 |
| Tb927.8.4490 | 71.3963 | 168.1380 | 148.9902 | 147.5321 | 138.9023 | 151.3336 | -0.1728 | 0.1428 |
| Tb927.8.4500 | 46.7769 | 112.8927 | 51.4694 | 102.9941 | 79.4682 | 98.7333 | -0.4073 | 0.3383 |
| Tb927.8.4510 | 465.3071 | 302.6485 | 281.7270 | 203.9999 | 186.9839 | 165.1304 | 0.9176 | 3.3413 |
| Tb927.8.4530 | 135.4068 | 163.3341 | 203.1685 | 182.9239 | 198.3365 | 200.4847 | -0.2165 | 0.2940 |
| Tb927.8.4540 | 17.2336 | 76.8631 | 32.5070 | 63.2280 | 48.0816 | 35.7854 | -0.2119 | 0.0900 |
| Tb927.8.4560 | 605.6378 | 655.7383 | 503.8579 | 389.3098 | 440.0799 | 469.5222 | 0.4445 | 1.7716 |
| Tb927.8.4590 | 12.3097 | 21.6177 | 21.6713 | 32.6082 | 18.6984 | 34.4920 | -0.6260 | 0.3204 |
| Tb927.8.4620 | 246.1942 | 196.9617 | 268.1824 | 207.5788 | 273.7978 | 250.4981 | -0.0439 | 0.0420 |
| Tb927.8.4630 | 78.7821 | 33.6276 | 32.5070 | 35.3918 | 43.7409 | 20.6952 | 0.5379 | 0.3230 |
| Tb927.8.4670 | 46.7769 | 52.8434 | 54.1783 | 29.0292 | 18.0306 | 31.0428 | 0.9805 | 1.0107 |
| Tb927.8.4680 | 364.3674 | 345.8840 | 319.6518 | 501.8477 | 433.0680 | 455.2942 | -0.4314 | 1.6234 |
| Tb927.8.4695 | 214.1890 | 264.2169 | 138.1546 | 160.6549 | 133.8938 | 142.7106 | 0.5002 | 0.8482 |
| Tb927.8.4760 | 445.6115 | 465.9825 | 465.9331 | 420.3273 | 414.0357 | 390.6218 | 0.1689 | 0.4248 |

| | | | | | | | | |
|---|---|---|---|---|---|---|---|---|
| Tb927.8.4770 | 7.3858 | 7.2059 | 13.5446 | 51.2982 | 42.4053 | 41.3904 | -2.2778 | 2.4991 |
| Tb927.8.4790 | 105.8635 | 108.0887 | 127.3189 | 137.9882 | 143.5769 | 118.9974 | -0.2342 | 0.2722 |
| Tb927.8.480 | 664.7244 | 547.6496 | 381.9568 | 541.6138 | 649.4351 | 577.7408 | -0.1477 | 0.2319 |
| Tb927.8.4800 | 78.7821 | 139.3144 | 83.9763 | 91.0643 | 84.8105 | 60.3610 | 0.3568 | 0.3291 |
| Tb927.8.4810 | 859.2178 | 975.2006 | 826.2186 | 887.1809 | 838.4224 | 876.5277 | 0.0335 | 0.0670 |
| Tb927.8.4820 | 29.5433 | 2.4020 | 8.1267 | 1.1930 | 2.0034 | 0.4311 | 3.4460 | 1.6103 |
| Tb927.8.4830 | 9.8478 | 52.8434 | 13.5446 | 15.1111 | 23.7069 | 32.3362 | 0.1083 | 0.0285 |
| Tb927.8.4840 | 231.4226 | 230.5893 | 249.2200 | 21.4737 | 25.3764 | 43.1150 | 2.9881 | 19.6521 |
| Tb927.8.4850 | 379.1391 | 384.3155 | 438.8440 | 561.8945 | 495.1734 | 621.7181 | -0.4825 | 1.9833 |
| Tb927.8.4895 | 54.1627 | 62.4513 | 35.2159 | 4.7719 | 4.0068 | 12.5033 | 2.8507 | 4.2165 |
| Tb927.8.4910 | 662.2624 | 518.8259 | 541.7827 | 519.7424 | 525.5583 | 607.4901 | 0.0607 | 0.0980 |
| Tb927.8.4930 | 66.4724 | 43.2355 | 124.6100 | 93.8479 | 75.4614 | 113.8236 | -0.2802 | 0.1942 |
| Tb927.8.4940 | 96.0157 | 67.2552 | 13.5446 | 58.0585 | 41.0697 | 69.8463 | 0.0732 | 0.0253 |
| Tb927.8.4960 | 39.3911 | 45.6375 | 40.6337 | 61.2397 | 43.0731 | 64.2413 | -0.4211 | 0.3198 |
| Tb927.8.4970 | 78.7821 | 57.6473 | 67.7228 | 80.3274 | 73.4580 | 93.5595 | -0.2765 | 0.2420 |
| Tb927.8.4980 | 61.5486 | 48.0394 | 78.5585 | 69.5906 | 77.7987 | 81.9185 | -0.2907 | 0.2428 |
| Tb927.8.4990 | 61.5486 | 31.2256 | 51.4694 | 76.3508 | 81.1377 | 80.1939 | -0.7236 | 0.8363 |
| Tb927.8.5000 | 66.4724 | 45.6375 | 46.0515 | 83.5087 | 73.7919 | 94.8530 | -0.6702 | 0.8025 |
| Tb927.8.5010 | 39.3911 | 60.0493 | 46.0515 | 82.7134 | 84.8105 | 82.3496 | -0.7781 | 1.0304 |
| Tb927.8.5020 | 356.9816 | 285.8347 | 292.5627 | 288.3040 | 220.3739 | 294.4753 | 0.2214 | 0.3713 |
| Tb927.8.5030 | 88.6299 | 74.4611 | 102.9387 | 86.6900 | 52.7562 | 67.6905 | 0.3596 | 0.3339 |
| Tb927.8.5050 | 128.0210 | 48.0394 | 59.5961 | 58.8538 | 44.4087 | 39.6658 | 0.7227 | 0.6630 |
| Tb927.8.5060 | 118.1732 | 110.4907 | 75.8496 | 123.6725 | 137.5667 | 129.3450 | -0.3548 | 0.4495 |
| Tb927.8.5110 | 1410.6928 | 1477.2127 | 1427.5974 | 1346.8765 | 1514.5695 | 1262.4068 | 0.0652 | 0.1747 |
| Tb927.8.5120 | 88.6299 | 60.0493 | 65.0139 | 112.9356 | 81.1377 | 72.0020 | -0.3156 | 0.2689 |
| Tb927.8.5130 | 24.6194 | 57.6473 | 18.9624 | 34.9941 | 37.0629 | 8.6230 | 0.3303 | 0.1158 |
| Tb927.8.5140 | 246.1942 | 180.1479 | 148.9902 | 366.6431 | 327.5557 | 351.3871 | -0.8583 | 3.3127 |
| Tb927.8.5160 | 765.6640 | 696.5718 | 612.2144 | 634.2687 | 733.2440 | 582.9146 | 0.0895 | 0.1684 |
| Tb927.8.5180 | 86.1680 | 120.0986 | 135.4457 | 148.3274 | 158.6024 | 187.5502 | -0.5355 | 0.9039 |
| Tb927.8.5190 | 105.8635 | 129.7065 | 130.0278 | 103.7894 | 87.8156 | 87.5234 | 0.3887 | 0.5274 |
| Tb927.8.520 | 91.0919 | 86.4710 | 46.0515 | 9.9415 | 6.6780 | 14.6591 | 2.8507 | 6.4999 |
| Tb927.8.5230 | 88.6299 | 33.6276 | 48.7604 | 69.9883 | 50.4189 | 60.3610 | -0.0787 | 0.0361 |
| Tb927.8.5240 | 125.5590 | 168.1380 | 173.3705 | 135.9999 | 106.8479 | 177.6337 | 0.1521 | 0.1355 |
| Tb927.8.5270 | 416.0682 | 410.7372 | 430.7172 | 412.3741 | 487.4937 | 446.6712 | -0.0996 | 0.1868 |
| Tb927.8.5280 | 51.7008 | 14.4118 | 16.2535 | 37.7778 | 61.4376 | 47.8576 | -0.8329 | 0.5441 |
| Tb927.8.5290 | 71.3963 | 216.1775 | 138.1546 | 108.1637 | 177.3008 | 146.5909 | -0.0206 | 0.0112 |
| Tb927.8.5330 | 416.0682 | 355.4918 | 433.4262 | 361.8712 | 402.6832 | 420.8023 | 0.0222 | 0.0270 |
| Tb927.8.5350 | 32.0052 | 52.8434 | 113.7744 | 152.7017 | 72.1224 | 162.1123 | -0.9690 | 0.9832 |
| Tb927.8.5380 | 199.4173 | 158.5301 | 178.7883 | 179.3449 | 202.6772 | 122.8777 | 0.0865 | 0.0734 |
| Tb927.8.5470 | 14.7717 | 2.4020 | 8.1267 | 33.8012 | 26.0442 | 21.9886 | -1.6972 | 1.0366 |
| Tb927.8.5480 | 2.4619 | 21.6177 | 21.6713 | 2.7836 | 14.0238 | 4.7426 | 1.0762 | 0.3447 |
| Tb927.8.550 | 76.3202 | 112.8927 | 127.3189 | 50.5029 | 72.1224 | 103.4760 | 0.4845 | 0.4666 |
| Tb927.8.5500 | 32.0052 | 36.0296 | 16.2535 | 134.8070 | 137.2328 | 137.9680 | -2.2689 | 7.0730 |
| Tb927.8.5510 | 46.7769 | 43.2355 | 24.3802 | 26.2456 | 37.7307 | 43.9773 | 0.0898 | 0.0361 |
| Tb927.8.5530 | 782.8976 | 977.6026 | 939.9930 | 654.9471 | 778.3204 | 691.9955 | 0.3449 | 1.4930 |
| Tb927.8.5540 | 61.5486 | 93.6769 | 81.2674 | 222.6900 | 189.9890 | 159.0943 | -1.2736 | 3.8637 |
| Tb927.8.5590 | 12.3097 | 21.6177 | 16.2535 | 39.3684 | 25.7103 | 30.1805 | -0.9218 | 0.5850 |
| Tb927.8.5600 | 910.9186 | 982.4065 | 869.5612 | 998.5258 | 981.9993 | 907.5704 | -0.0632 | 0.1556 |
| Tb927.8.5620 | 128.0210 | 79.2651 | 105.6476 | 74.3625 | 73.4580 | 114.6859 | 0.2542 | 0.2154 |
| Tb927.8.5630 | 32.0052 | 93.6769 | 51.4694 | 60.0468 | 115.1954 | 50.0134 | -0.3456 | 0.1984 |
| Tb927.8.5650 | 438.2257 | 350.6879 | 514.6936 | 494.2922 | 535.5753 | 500.5650 | -0.2346 | 0.5451 |
| Tb927.8.5660 | 91.0919 | 81.6670 | 56.8872 | 43.3450 | 99.1682 | 91.8349 | -0.0269 | 0.0129 |
| Tb927.8.5700 | 270.8136 | 307.4524 | 433.4262 | 315.3449 | 275.4673 | 261.7080 | 0.2437 | 0.4067 |
| Tb927.8.5730 | 457.9212 | 329.0701 | 568.8718 | 212.3508 | 261.4435 | 360.0101 | 0.7001 | 1.7289 |
| Tb927.8.5740 | 78.7821 | 129.7065 | 97.5209 | 126.0584 | 102.8411 | 132.7942 | -0.2385 | 0.2332 |
| Tb927.8.580 | 273.2756 | 319.4623 | 273.6003 | 290.2923 | 244.0808 | 312.5836 | 0.0347 | 0.0370 |
| Tb927.8.5810 | 2.4619 | 24.0197 | 10.8357 | 60.8421 | 67.1139 | 47.4265 | -2.2245 | 2.4951 |
| Tb927.8.5820 | 251.1181 | 237.7952 | 184.2061 | 231.4385 | 207.0179 | 191.4305 | 0.0983 | 0.1135 |
| Tb927.8.5870 | 49.2388 | 100.8828 | 16.2535 | 72.7719 | 78.1326 | 67.2594 | -0.3820 | 0.2153 |
| Tb927.8.590 | 4.9239 | 4.8039 | 35.2159 | 18.2924 | 30.7188 | 56.0495 | -1.2456 | 0.5878 |
| Tb927.8.5900 | 64.0105 | 12.0099 | 40.6337 | 47.7193 | 37.7307 | 64.6725 | -0.3653 | 0.1785 |
| Tb927.8.5910 | 381.6010 | 405.9332 | 422.5905 | 381.7542 | 330.5608 | 291.4573 | 0.2689 | 0.6301 |
| Tb927.8.595 | 29.5433 | 21.6177 | 24.3802 | 89.8713 | 71.1207 | 53.0314 | -1.5030 | 2.0920 |
| Tb927.8.5950 | 29.5433 | 12.0099 | 37.9248 | 23.8596 | 59.7681 | 72.4332 | -0.9815 | 0.6515 |
| Tb927.8.600 | 78.7821 | 19.2158 | 32.5070 | 75.5555 | 35.7273 | 54.7560 | -0.3452 | 0.1678 |
| Tb927.8.6000 | 1578.1049 | 1352.3102 | 1229.8467 | 991.3679 | 932.2482 | 973.9675 | 0.5229 | 4.5069 |
| Tb927.8.6033 | 71.3963 | 9.6079 | 13.5446 | 56.0701 | 46.7460 | 48.2888 | -0.6720 | 0.3339 |
| Tb927.8.6036 | 140.3307 | 57.6473 | 94.8120 | 173.3800 | 284.8165 | 222.9045 | -1.2195 | 2.7765 |
| Tb927.8.6038 | 110.7874 | 91.2749 | 48.7604 | 299.4385 | 256.7689 | 323.7935 | -1.8019 | 8.4024 |
| Tb927.8.6040 | 98.4777 | 136.9124 | 227.5487 | 91.0643 | 109.8530 | 153.9205 | 0.3802 | 0.3694 |

| | | | | | | | | |
|---|---|---|---|---|---|---|---|---|
| Tb927.8.6080 | 41.8530 | 14.4118 | 8.1267 | 15.9064 | 11.6865 | 23.7132 | 0.3368 | 0.1086 |
| Tb927.8.610 | 787.8215 | 682.1600 | 774.7493 | 648.1868 | 682.8251 | 751.9253 | 0.1075 | 0.2593 |
| Tb927.8.6100 | 14.7717 | 7.2059 | 5.4178 | 46.5263 | 28.0476 | 37.9412 | -2.0282 | 1.7240 |
| Tb927.8.6110 | 83.7060 | 180.1479 | 132.7368 | 100.2105 | 154.5956 | 116.8416 | 0.0936 | 0.0628 |
| Tb927.8.6120 | 352.0577 | 403.5313 | 465.9331 | 521.3331 | 570.3009 | 487.1993 | -0.3727 | 1.2287 |
| Tb927.8.6130 | 120.6352 | 196.9617 | 216.7131 | 176.5613 | 244.4147 | 189.7059 | -0.1957 | 0.2085 |
| Tb927.8.6140 | 46.7769 | 16.8138 | 29.7980 | 196.4444 | 176.9669 | 251.7915 | -2.7444 | 10.9493 |
| Tb927.8.6170 | 709.0393 | 617.3068 | 690.7729 | 660.5143 | 737.9186 | 806.2502 | -0.1287 | 0.3104 |
| Tb927.8.6220 | 120.6352 | 144.1183 | 238.3844 | 122.0818 | 118.8683 | 104.7694 | 0.5362 | 0.8030 |
| Tb927.8.6250 | 110.7874 | 163.3341 | 102.9387 | 91.8596 | 123.5429 | 107.3563 | 0.2269 | 0.2227 |
| Tb927.8.6270 | 34.4672 | 81.6670 | 78.5585 | 31.8129 | 36.0612 | 31.9051 | 0.9619 | 1.0618 |
| Tb927.8.630 | 686.8818 | 665.3462 | 728.6977 | 613.1927 | 644.0927 | 573.4293 | 0.1835 | 0.5840 |
| Tb927.8.6310 | 56.6247 | 74.4611 | 56.8872 | 79.5321 | 52.7562 | 26.7313 | 0.2418 | 0.1271 |
| Tb927.8.6330 | 2082.8030 | 2543.6882 | 1996.4692 | 310.1753 | 407.6917 | 443.2220 | 2.5126 | 64.6385 |
| Tb927.8.6370 | 78.7821 | 141.7163 | 138.1546 | 247.3449 | 223.0451 | 197.4666 | -0.8989 | 2.3074 |
| Tb927.8.6380 | 59.0866 | 86.4710 | 65.0139 | 82.3158 | 101.8394 | 58.2052 | -0.2028 | 0.1384 |
| Tb927.8.6390 | 68.9344 | 110.4907 | 81.2674 | 153.8947 | 131.2226 | 126.7581 | -0.6575 | 1.0952 |
| Tb927.8.640 | 68.9344 | 36.0296 | 46.0515 | 51.6959 | 39.4002 | 34.0608 | 0.2709 | 0.1608 |
| Tb927.8.6410 | 189.5695 | 108.0887 | 16.2535 | 90.2690 | 118.2005 | 95.7153 | 0.0494 | 0.0167 |
| Tb927.8.6460 | 49.2388 | 79.2651 | 89.3941 | 45.7310 | 52.7562 | 47.8576 | 0.5707 | 0.5867 |
| Tb927.8.6470 | 179.7218 | 343.4820 | 262.7646 | 241.7777 | 165.9482 | 141.4172 | 0.5177 | 0.7845 |
| Tb927.8.6490 | 27.0814 | 31.2256 | 8.1267 | 50.5029 | 44.4087 | 19.8329 | -0.7788 | 0.4202 |
| Tb927.8.6500 | 86.1680 | 86.4710 | 162.5348 | 446.9705 | 503.5209 | 441.0663 | -2.0641 | 15.1532 |
| Tb927.8.6510 | 93.5538 | 144.1183 | 54.1783 | 75.9532 | 91.4885 | 77.1758 | 0.2603 | 0.1977 |
| Tb927.8.6520 | 231.4226 | 105.6868 | 140.8635 | 208.3742 | 192.6602 | 163.4058 | -0.2398 | 0.2428 |
| Tb927.8.6540 | 300.3569 | 242.5992 | 295.2716 | 332.0466 | 343.2490 | 257.8276 | -0.1567 | 0.2319 |
| Tb927.8.6550 | 61.5486 | 100.8828 | 65.0139 | 79.9298 | 103.5089 | 81.0562 | -0.2153 | 0.1685 |
| Tb927.8.6570 | 925.6902 | 751.8172 | 850.5988 | 644.6079 | 878.1565 | 751.9253 | 0.1516 | 0.3366 |
| Tb927.8.6580 | 56.6247 | 62.4513 | 124.6100 | 50.1052 | 63.1071 | 45.2707 | 0.6126 | 0.5837 |
| Tb927.8.6590 | 492.3884 | 410.7372 | 362.9944 | 547.1810 | 483.4869 | 566.9621 | -0.3333 | 0.9920 |
| Tb927.8.6600 | 96.0157 | 72.0592 | 94.8120 | 152.3040 | 155.5973 | 149.1778 | -0.8007 | 1.8159 |
| Tb927.8.6650 | 34.4672 | 43.2355 | 21.6713 | 1165.5433 | 931.9143 | 967.5003 | -4.9309 | 69.5944 |
| Tb927.8.6660 | 46.7769 | 86.4710 | 48.7604 | 110.5497 | 91.4885 | 69.8463 | -0.5749 | 0.5702 |
| Tb927.8.6680 | 2.4619 | 19.2158 | 35.2159 | 26.2456 | 29.0493 | 52.6003 | -0.9341 | 0.4580 |
| Tb927.8.670 | 9.8478 | 14.4118 | 10.8357 | 30.2222 | 23.0391 | 27.5936 | -1.2002 | 0.7560 |
| Tb927.8.6710 | 2.4619 | 9.6079 | 2.7089 | 7.5556 | 11.3526 | 15.0902 | -1.1862 | 0.3658 |
| Tb927.8.6730 | 4.9239 | 4.8039 | 2.7089 | 5.9649 | 7.3458 | 1.2934 | -0.2303 | 0.0332 |
| Tb927.8.6740 | 24.6194 | 31.2256 | 43.3426 | 52.4912 | 39.4002 | 46.9953 | -0.4908 | 0.3422 |
| Tb927.8.6770 | 199.4173 | 194.5597 | 205.8774 | 248.1402 | 265.1164 | 246.6177 | -0.3422 | 0.7695 |
| Tb927.8.6790 | 14.7717 | 14.4118 | 21.6713 | 6.3626 | 23.7069 | 14.2279 | 0.1913 | 0.0524 |
| Tb927.8.680 | 132.9449 | 72.0592 | 132.7368 | 86.2924 | 83.8088 | 91.4038 | 0.3660 | 0.3942 |
| Tb927.8.6810 | 27.0814 | 28.8237 | 51.4694 | 13.1228 | 7.3458 | 9.0541 | 1.8598 | 1.9294 |
| Tb927.8.6850 | 9.8478 | 19.2158 | 10.8357 | 71.9766 | 87.4817 | 83.6431 | -2.5984 | 4.9542 |
| Tb927.8.6860 | 519.4698 | 634.1206 | 549.9094 | 228.6549 | 262.7791 | 270.7621 | 1.1609 | 11.3438 |
| Tb927.8.6870 | 1046.3254 | 972.7986 | 1097.1100 | 851.7891 | 876.4870 | 929.9902 | 0.2286 | 1.0710 |
| Tb927.8.6880 | 174.7979 | 132.1085 | 192.3329 | 81.9181 | 131.5565 | 114.2547 | 0.6040 | 1.0036 |
| Tb927.8.690 | 41.8530 | 2.4020 | 65.0139 | 46.9240 | 35.7273 | 22.4198 | 0.0482 | 0.0131 |
| Tb927.8.6920 | 29.5433 | 19.2158 | 59.5961 | 58.8538 | 28.7154 | 45.2707 | -0.3027 | 0.1412 |
| Tb927.8.6930 | 36.9291 | 40.8335 | 37.9248 | 57.6608 | 45.0765 | 47.4265 | -0.3753 | 0.2666 |
| Tb927.8.6970 | 288.0472 | 384.3155 | 235.6755 | 252.5145 | 342.9151 | 299.2180 | 0.0239 | 0.0207 |
| Tb927.8.6990 | 12.3097 | 7.2059 | 21.6713 | 54.8772 | 59.7681 | 64.6725 | -2.1409 | 2.9020 |
| Tb927.8.7000 | 41.8530 | 52.8434 | 56.8872 | 62.8304 | 87.1478 | 64.2413 | -0.5024 | 0.4695 |
| Tb927.8.7010 | 44.3150 | 7.2059 | 10.8357 | 69.1929 | 52.0884 | 72.4332 | -1.6293 | 1.5252 |
| Tb927.8.7030 | 192.0315 | 175.3439 | 208.5863 | 209.9648 | 251.0926 | 196.1732 | -0.1931 | 0.2734 |
| Tb927.8.7050 | 322.5144 | 345.8840 | 438.8440 | 334.0349 | 292.4962 | 268.1752 | 0.3049 | 0.6742 |
| Tb927.8.7070 | 337.2861 | 290.6386 | 333.1964 | 499.4617 | 394.3357 | 475.9894 | -0.5115 | 1.8682 |
| Tb927.8.7090 | 526.8556 | 434.7569 | 465.9331 | 285.1227 | 396.0052 | 365.6151 | 0.4471 | 1.3665 |
| Tb927.8.7110 | 721.3490 | 1107.3090 | 942.7019 | 1148.0462 | 1054.1217 | 1006.3038 | -0.2111 | 0.5439 |
| Tb927.8.7170 | 68.9344 | 389.1194 | 262.7646 | 371.8127 | 293.1640 | 330.2608 | -0.4653 | 0.2008 |
| Tb927.8.7180 | 120.6352 | 93.6769 | 70.4318 | 69.1929 | 55.0935 | 74.5889 | 0.5226 | 0.6012 |
| Tb927.8.7190 | 66.4724 | 124.9025 | 94.8120 | 269.2162 | 203.0111 | 220.7487 | -1.2741 | 4.1428 |
| Tb927.8.720 | 140.3307 | 86.4710 | 135.4457 | 260.0701 | 309.8590 | 231.5275 | -1.1497 | 4.0853 |
| Tb927.8.7220 | 39.3911 | 43.2355 | 124.6100 | 23.8596 | 35.7273 | 36.2166 | 1.1053 | 1.0357 |
| Tb927.8.7230 | 4.9239 | 52.8434 | 65.0139 | 56.8655 | 41.7375 | 44.4084 | -0.2246 | 0.0821 |
| Tb927.8.7250 | 157.5643 | 170.5400 | 130.0278 | 152.3040 | 201.6755 | 162.1123 | -0.1702 | 0.1931 |
| Tb927.8.7255 | 39.3911 | 28.8237 | 16.2535 | 76.3508 | 76.1292 | 90.5415 | -1.5146 | 2.4098 |
| Tb927.8.7270 | 17.2336 | 33.6276 | 21.6713 | 16.3041 | 17.6967 | 23.7132 | 0.3343 | 0.1402 |
| Tb927.8.7280 | 251.1181 | 355.4918 | 365.7033 | 268.4209 | 230.3909 | 299.6491 | 0.2839 | 0.5117 |
| Tb927.8.7320 | 7.3858 | 4.8039 | 10.8357 | 0.7953 | 2.3373 | 1.2934 | 2.3605 | 0.8207 |
| Tb927.8.7330 | 14.7717 | 21.6177 | 65.0139 | 79.5321 | 85.4783 | 95.7153 | -1.3788 | 1.6036 |

| | | | | | | | | |
|---|---|---|---|---|---|---|---|---|
| Tb927.8.7370 | 265.8897 | 264.2169 | 316.9429 | 155.4853 | 133.5599 | 172.0288 | 0.8772 | 3.6422 |
| Tb927.8.7380 | 9.8478 | 24.0197 | 18.9624 | 15.5088 | 16.3611 | 22.8509 | -0.0490 | 0.0143 |
| Tb927.8.7390 | 34.4672 | 43.2355 | 27.0891 | 268.4209 | 278.4724 | 269.8998 | -2.9535 | 19.2096 |
| Tb927.8.7440 | 145.2546 | 204.1676 | 148.9902 | 159.4619 | 104.5106 | 159.5254 | 0.2382 | 0.2561 |
| Tb927.8.7480 | 246.1942 | 230.5893 | 189.6239 | 235.8128 | 226.3841 | 230.6652 | -0.0535 | 0.0599 |
| Tb927.8.7490 | 2.4619 | 12.0099 | 2.7089 | 2.3860 | 0.6678 | 0.4311 | 2.3125 | 0.5742 |
| Tb927.8.7510 | 56.6247 | 33.6276 | 35.2159 | 66.4093 | 41.7375 | 73.7266 | -0.5321 | 0.4044 |
| Tb927.8.7520 | 76.3202 | 151.3242 | 59.5961 | 68.0000 | 46.0782 | 68.9840 | 0.6563 | 0.6469 |
| Tb927.8.7530 | 273.2756 | 247.4031 | 295.2716 | 246.5496 | 204.6806 | 199.6224 | 0.3248 | 0.6781 |
| Tb927.8.7570 | 145.2546 | 74.4611 | 151.6992 | 84.3041 | 115.5293 | 110.8055 | 0.2538 | 0.2241 |
| Tb927.8.7580 | 83.7060 | 43.2355 | 59.5961 | 105.7777 | 46.4121 | 85.7988 | -0.3504 | 0.2359 |
| Tb927.8.7680 | 24.6194 | 21.6177 | 37.9248 | 6.7602 | 6.6780 | 9.9164 | 1.8481 | 1.6597 |
| Tb927.8.7700 | 19.6955 | 36.0296 | 37.9248 | 3.9766 | 7.0119 | 6.8984 | 2.3847 | 2.5991 |
| Tb927.8.7720 | 73.8583 | 50.4414 | 21.6713 | 211.5555 | 157.2668 | 117.2728 | -1.7266 | 3.5929 |
| Tb927.8.7740 | 563.7847 | 564.4634 | 628.4679 | 843.4382 | 930.2448 | 851.9521 | -0.5814 | 4.7298 |
| Tb927.8.7750 | 41.8530 | 69.6572 | 78.5585 | 19.8830 | 35.7273 | 38.3723 | 1.0135 | 1.0670 |
| Tb927.8.7760 | 361.9055 | 297.8445 | 303.3983 | 265.2396 | 246.7520 | 285.4212 | 0.2736 | 0.6068 |
| Tb927.8.7800 | 2043.4119 | 2017.6564 | 1863.7325 | 1642.7361 | 1686.5279 | 1748.3127 | 0.2234 | 1.5860 |
| Tb927.8.7810 | 14.7717 | 28.8237 | 2.7089 | 38.5731 | 50.7528 | 35.3543 | -1.4105 | 1.0036 |
| Tb927.8.7820 | 448.0735 | 348.2859 | 422.5905 | 3807.6005 | 3653.5316 | 3442.7316 | -3.1631 | 181.5067 |
| Tb927.8.7830 | 34.4672 | 45.6375 | 81.2674 | 21.4737 | 34.3917 | 43.1150 | 0.6998 | 0.5174 |
| Tb927.8.7840 | 41.8530 | 43.2355 | 37.9248 | 119.2982 | 170.2889 | 161.6812 | -1.8734 | 5.8382 |
| Tb927.8.7850 | 46.7769 | 19.2158 | 46.0515 | 68.3976 | 83.1410 | 97.8710 | -1.1608 | 1.5100 |
| Tb927.8.7870 | 253.5800 | 216.1775 | 205.8774 | 194.4560 | 215.6993 | 201.7781 | 0.1437 | 0.2042 |
| Tb927.8.7890 | 221.5748 | 184.9518 | 284.4359 | 205.5905 | 214.6976 | 240.1505 | 0.0618 | 0.0627 |
| Tb927.8.7900 | 243.7323 | 184.9518 | 235.6755 | 207.9765 | 208.6874 | 235.8390 | 0.0249 | 0.0230 |
| Tb927.8.7920 | 214.1890 | 182.5499 | 219.4220 | 202.8069 | 198.3365 | 198.7601 | 0.0370 | 0.0370 |
| Tb927.8.7930 | 211.7270 | 187.3538 | 254.6379 | 215.5321 | 200.6738 | 231.0963 | 0.0118 | 0.0113 |
| Tb927.8.7940 | 236.3464 | 194.5597 | 246.5111 | 208.3742 | 205.0145 | 206.5208 | 0.1260 | 0.1731 |
| Tb927.8.7960 | 674.5721 | 689.3659 | 744.9512 | 889.9645 | 845.7682 | 913.1754 | -0.3296 | 1.8121 |
| Tb927.8.7970 | 54.1627 | 40.8335 | 89.3941 | 226.6666 | 302.5132 | 295.3376 | -2.1728 | 10.3821 |
| Tb927.8.7980 | 253.5800 | 374.7076 | 311.5250 | 197.6373 | 212.0264 | 96.1464 | 0.8926 | 1.8758 |
| Tb927.8.8010 | 68.9344 | 62.4513 | 113.7744 | 245.3566 | 154.2617 | 229.8029 | -1.3669 | 3.7076 |
| Tb927.8.8020 | 73.8583 | 33.6276 | 32.5070 | 50.5029 | 77.1309 | 74.1578 | -0.5244 | 0.3976 |
| Tb927.8.8030 | 68.9344 | 69.6572 | 78.5585 | 39.3684 | 45.4104 | 84.0742 | 0.3640 | 0.2626 |
| Tb927.8.8040 | 726.2729 | 441.9628 | 455.0975 | 710.6195 | 903.1990 | 660.9527 | -0.4863 | 1.2990 |
| Tb927.8.8050 | 115.7113 | 69.6572 | 48.7604 | 57.2631 | 55.4274 | 55.1872 | 0.4842 | 0.4401 |
| Tb927.8.8070 | 494.8504 | 566.8654 | 406.3370 | 411.1811 | 390.3289 | 475.5583 | 0.2039 | 0.4276 |
| Tb927.8.810 | 108.3255 | 230.5893 | 287.1448 | 243.7660 | 287.1538 | 316.8951 | -0.4403 | 0.5804 |
| Tb927.8.8110 | 49.2388 | 48.0394 | 51.4694 | 62.0351 | 52.0884 | 51.3068 | -0.1541 | 0.0943 |
| Tb927.8.8120 | 76.3202 | 103.2848 | 167.9526 | 83.1111 | 100.1699 | 75.8824 | 0.4171 | 0.4276 |
| Tb927.8.8140 | 110.7874 | 148.9223 | 121.9011 | 197.6373 | 291.1606 | 246.6177 | -0.9457 | 2.8055 |
| Tb927.8.8180 | 49.2388 | 50.4414 | 73.1407 | 36.9824 | 85.1444 | 73.2955 | -0.1821 | 0.0974 |
| Tb927.8.820 | 164.9501 | 213.7755 | 124.6100 | 225.4736 | 249.7570 | 263.8637 | -0.5493 | 1.1920 |
| Tb927.8.8215 | 544.0892 | 305.0504 | 411.7548 | 296.2572 | 227.7197 | 368.6331 | 0.4990 | 0.9753 |
| Tb927.8.8230 | 83.7060 | 60.0493 | 138.1546 | 116.1169 | 105.5123 | 120.7220 | -0.2874 | 0.2566 |
| Tb927.8.8250 | 66.4724 | 38.4316 | 92.1031 | 116.1169 | 106.8479 | 119.4285 | -0.8056 | 1.1522 |
| Tb927.8.8260 | 61.5486 | 38.4316 | 111.0655 | 116.9122 | 121.8734 | 123.7400 | -0.7906 | 1.0206 |
| Tb927.8.8280 | 29.5433 | 98.4808 | 37.9248 | 85.0994 | 100.8377 | 109.0809 | -0.8233 | 0.8251 |
| Tb927.8.8300 | 49.2388 | 57.6473 | 67.7228 | 53.6842 | 41.4036 | 58.6364 | 0.1829 | 0.1145 |
| Tb927.8.8310 | 71.3963 | 76.8631 | 18.9624 | 44.5380 | 36.7290 | 31.0428 | 0.5815 | 0.3784 |
| Tb927.8.8320 | 445.6115 | 314.6583 | 346.7409 | 420.7249 | 409.3612 | 449.2581 | -0.2081 | 0.4294 |
| Tb927.8.8330 | 14.7717 | 43.2355 | 35.2159 | 68.7953 | 56.0952 | 50.4445 | -0.9121 | 0.8249 |
| Tb927.8.8340 | 150.1785 | 115.2947 | 73.1407 | 165.8245 | 115.8632 | 157.8008 | -0.3708 | 0.4059 |
| Tb927.8.8350 | 7.3858 | 14.4118 | 5.4178 | 18.2924 | 18.3645 | 8.6230 | -0.7261 | 0.2470 |
| Tb927.8.840 | 371.7533 | 357.8938 | 325.0696 | 207.9765 | 219.3722 | 223.3356 | 0.6980 | 3.4834 |
| Tb927.8.860 | 1194.0419 | 972.7986 | 929.1573 | 915.4148 | 971.9823 | 790.2977 | 0.2097 | 0.6294 |
| Tb927.8.870 | 110.7874 | 175.3439 | 143.5724 | 385.7308 | 385.3204 | 360.0101 | -1.3953 | 8.9509 |
| Tb927.8.880 | 56.6247 | 52.8434 | 43.3426 | 132.4210 | 62.1054 | 76.3135 | -0.8225 | 0.8842 |
| Tb927.8.890 | 68.9344 | 21.6177 | 43.3426 | 101.0058 | 62.1054 | 94.4218 | -0.9442 | 0.9804 |
| Tb927.8.900 | 46.7769 | 24.0197 | 13.5446 | 104.1871 | 98.5004 | 117.2728 | -1.9125 | 3.7930 |
| Tb927.8.990 | 19.6955 | 19.2158 | 18.9624 | 484.3506 | 526.5600 | 513.4995 | -4.7187 | 39.7785 |
| Tb927.9.10000 | 258.5039 | 281.0307 | 214.0042 | 193.6607 | 213.6959 | 166.4238 | 0.3944 | 0.8251 |
| Tb927.9.10010 | 211.7270 | 295.4425 | 303.3983 | 220.3040 | 221.3756 | 235.8390 | 0.2576 | 0.4596 |
| Tb927.9.10040 | 49.2388 | 7.2059 | 13.5446 | 9.1462 | 8.0136 | 1.7246 | 1.8867 | 0.9220 |
| Tb927.9.10050 | 91.0919 | 156.1282 | 73.1407 | 96.6315 | 140.2379 | 86.2300 | -0.0091 | 0.0052 |
| Tb927.9.10070 | 135.4068 | 187.3538 | 251.9290 | 209.5672 | 259.1062 | 218.1618 | -0.2616 | 0.3430 |
| Tb927.9.10080 | 349.5958 | 165.7361 | 89.3941 | 237.8011 | 185.9822 | 279.3851 | -0.2143 | 0.1498 |
| Tb927.9.10100 | 2974.0261 | 3405.9961 | 3085.4524 | 2142.1978 | 2319.2680 | 2396.7620 | 0.4652 | 6.3366 |
| Tb927.9.10140 | 275.7375 | 631.7186 | 582.4164 | 369.0291 | 392.6662 | 367.7708 | 0.3989 | 0.6569 |

| | | | | | | | | |
|---|---|---|---|---|---|---|---|---|
| Tb927.9.10150 | 44.3150 | 31.2256 | 40.6337 | 95.4386 | 70.1190 | 72.4332 | -1.0363 | 1.4193 |
| Tb927.9.10160 | 56.6247 | 88.8730 | 75.8496 | 174.1754 | 154.2617 | 121.1531 | -1.0223 | 2.1906 |
| Tb927.9.10170 | 78.7821 | 112.8927 | 62.3050 | 154.6900 | 119.8700 | 130.2073 | -0.6663 | 1.0237 |
| Tb927.9.10250 | 201.8793 | 237.7952 | 224.8398 | 260.4677 | 237.4028 | 215.1438 | -0.1018 | 0.1284 |
| Tb927.9.10370 | 51.7008 | 43.2355 | 65.0139 | 125.6608 | 81.1377 | 106.9252 | -0.9759 | 1.5146 |
| Tb927.9.10470 | 64.0105 | 31.2256 | 54.1783 | 7.9532 | 7.6797 | 5.6049 | 2.8090 | 5.1552 |
| Tb927.9.10490 | 81.2441 | 218.5794 | 102.9387 | 106.5730 | 111.5225 | 86.2300 | 0.4070 | 0.3713 |
| Tb927.9.10500 | 1021.7060 | 1061.6716 | 818.0919 | 933.3095 | 955.2873 | 937.3198 | 0.0399 | 0.0768 |
| Tb927.9.10520 | 324.9764 | 196.9617 | 262.7646 | 284.3273 | 259.7740 | 254.3784 | -0.0259 | 0.0230 |
| Tb927.9.10530 | 128.0210 | 177.7459 | 143.5724 | 186.9005 | 146.2481 | 169.8730 | -0.1608 | 0.1777 |
| Tb927.9.10560 | 531.7795 | 343.4820 | 425.2994 | 458.1050 | 454.1037 | 501.4273 | -0.1204 | 0.1936 |
| Tb927.9.10580 | 320.0525 | 398.7273 | 522.8203 | 428.6782 | 394.0018 | 404.8497 | 0.0137 | 0.0143 |
| Tb927.9.10650 | 100.9396 | 187.3538 | 83.9763 | 69.1929 | 66.7800 | 91.4038 | 0.7166 | 0.9257 |
| Tb927.9.10660 | 105.8635 | 38.4316 | 32.5070 | 66.4093 | 81.1377 | 55.1872 | -0.1944 | 0.0974 |
| Tb927.9.10670 | 241.2703 | 362.6978 | 279.0181 | 374.9940 | 407.3578 | 394.9333 | -0.4136 | 1.1173 |
| Tb927.9.10680 | 384.0630 | 490.0023 | 414.4638 | 293.8712 | 215.3654 | 275.0736 | 0.7180 | 2.9591 |
| Tb927.9.10690 | 216.6509 | 281.0307 | 219.4220 | 22.6667 | 33.0561 | 42.6838 | 2.8684 | 19.3185 |
| Tb927.9.10710 | 177.2598 | 204.1676 | 289.8537 | 161.0526 | 120.8717 | 132.3630 | 0.6935 | 1.5741 |
| Tb927.9.10820 | 201.8793 | 264.2169 | 205.8774 | 217.1227 | 232.3943 | 205.6585 | 0.0379 | 0.0372 |
| Tb927.9.10830 | 27.0814 | 14.4118 | 10.8357 | 60.4444 | 53.4240 | 65.9659 | -1.7723 | 2.2885 |
| Tb927.9.10850 | 68.9344 | 91.2749 | 73.1407 | 75.9532 | 73.4580 | 63.8102 | 0.1313 | 0.0944 |
| Tb927.9.10890 | 1080.7926 | 1162.5544 | 1078.1476 | 1328.5842 | 1242.4411 | 1273.1855 | -0.2102 | 1.1046 |
| Tb927.9.10920 | 56.6247 | 69.6572 | 108.3565 | 56.0701 | 52.4223 | 58.6364 | 0.4844 | 0.4750 |
| Tb927.9.10930 | 398.8346 | 389.1194 | 455.0975 | 516.1635 | 406.3561 | 464.7795 | -0.1594 | 0.3167 |
| Tb927.9.10950 | 1014.3201 | 778.2389 | 734.1156 | 650.5728 | 645.7622 | 568.2555 | 0.4390 | 1.9026 |
| Tb927.9.11000 | 12.3097 | 36.0296 | 67.7228 | 38.5731 | 42.7392 | 45.2707 | -0.1344 | 0.0515 |
| Tb927.9.11030 | 120.6352 | 115.2947 | 189.6239 | 268.8186 | 241.0757 | 349.2314 | -1.0184 | 3.0751 |
| Tb927.9.11040 | 66.4724 | 86.4710 | 70.4318 | 91.4619 | 87.4817 | 111.2367 | -0.3749 | 0.4019 |
| Tb927.9.11130 | 1171.8844 | 951.1809 | 999.5891 | 693.9178 | 709.2032 | 711.3973 | 0.5626 | 4.9120 |
| Tb927.9.1120 | 310.2047 | 453.9727 | 270.8913 | 606.0348 | 517.8786 | 555.7522 | -0.6949 | 2.6777 |
| Tb927.9.11220 | 54.1627 | 33.6276 | 59.5961 | 4.7719 | 2.6712 | 5.1738 | 3.5562 | 7.1327 |
| Tb927.9.11260 | 192.0315 | 254.6090 | 219.4220 | 198.0350 | 184.6466 | 214.2815 | 0.1594 | 0.2217 |
| Tb927.9.11300 | 32.0052 | 9.6079 | 21.6713 | 66.0117 | 42.4053 | 26.3001 | -1.0933 | 0.7480 |
| Tb927.9.11330 | 83.7060 | 266.6189 | 92.1031 | 135.2046 | 121.5395 | 141.4172 | 0.1562 | 0.0942 |
| Tb927.9.11470 | 726.2729 | 811.8665 | 701.6086 | 73.1696 | 86.4800 | 89.6792 | 3.1679 | 84.8327 |
| Tb927.9.11490 | 723.8110 | 871.9158 | 728.6977 | 74.7602 | 85.8122 | 81.0562 | 3.2655 | 91.3620 |
| Tb927.9.11510 | 137.8688 | 127.3045 | 89.3941 | 35.3918 | 19.7001 | 31.0428 | 2.0479 | 6.0750 |
| Tb927.9.11520 | 24.6194 | 45.6375 | 35.2159 | 116.1169 | 123.2090 | 137.5368 | -1.8351 | 4.9380 |
| Tb927.9.11560 | 263.4278 | 187.3538 | 257.3468 | 156.6783 | 191.6585 | 207.3831 | 0.3481 | 0.5992 |
| Tb927.9.11640 | 189.5695 | 129.7065 | 116.4833 | 180.1403 | 235.0655 | 208.6765 | -0.5157 | 0.9257 |
| Tb927.9.11660 | 135.4068 | 105.6868 | 108.3565 | 118.1052 | 114.5276 | 122.0154 | -0.0202 | 0.0144 |
| Tb927.9.11700 | 78.7821 | 38.4316 | 29.7980 | 56.0701 | 24.7086 | 45.7019 | 0.2226 | 0.1015 |
| Tb927.9.11740 | 86.1680 | 7.2059 | 43.3426 | 31.8129 | 34.3917 | 15.0902 | 0.7472 | 0.3473 |
| Tb927.9.11750 | 251.1181 | 314.6583 | 227.5487 | 284.3273 | 250.7587 | 270.3310 | -0.0188 | 0.0182 |
| Tb927.9.11820 | 283.1233 | 290.6386 | 279.0181 | 248.5379 | 294.8335 | 226.7848 | 0.1462 | 0.2230 |
| Tb927.9.11830 | 307.7428 | 401.1293 | 289.8537 | 217.1227 | 229.7231 | 207.8142 | 0.6111 | 2.1407 |
| Tb927.9.11840 | 66.4724 | 21.6177 | 46.0515 | 9.5439 | 5.3424 | 8.6230 | 2.5164 | 3.3462 |
| Tb927.9.11870 | 152.6404 | 124.9025 | 108.3565 | 147.1344 | 151.2566 | 137.9680 | -0.1752 | 0.1944 |
| Tb927.9.11880 | 32.0052 | 2.4020 | 10.8357 | 104.5847 | 146.5820 | 104.7694 | -2.9748 | 5.8282 |
| Tb927.9.11930 | 46.7769 | 28.8237 | 67.7228 | 82.7134 | 63.4410 | 83.6431 | -0.6889 | 0.6859 |
| Tb927.9.11970 | 450.5354 | 562.0614 | 365.7033 | 295.0642 | 395.6713 | 351.3871 | 0.4052 | 0.9885 |
| Tb927.9.12000 | 86.1680 | 134.5104 | 113.7744 | 101.0058 | 102.8411 | 125.4646 | 0.0236 | 0.0151 |
| Tb927.9.12040 | 59.0866 | 55.2454 | 46.0515 | 25.8479 | 45.0765 | 28.8870 | 0.6831 | 0.5878 |
| Tb927.9.12070 | 2.4619 | 12.0099 | 46.0515 | 14.3158 | 25.3764 | 40.5281 | -0.4201 | 0.1244 |
| Tb927.9.12140 | 4.9239 | 4.8039 | 13.5446 | 91.4619 | 131.8904 | 111.6678 | -3.8782 | 8.4413 |
| Tb927.9.12150 | 71.3963 | 115.2947 | 54.1783 | 80.7251 | 50.4189 | 43.9773 | 0.4645 | 0.3705 |
| Tb927.9.12170 | 115.7113 | 64.8532 | 65.0139 | 118.5029 | 115.1954 | 142.2795 | -0.6114 | 0.8332 |
| Tb927.9.12240 | 36.9291 | 26.4217 | 65.0139 | 81.5204 | 80.1360 | 103.0448 | -1.0547 | 1.3854 |
| Tb927.9.12280 | 9.8478 | 33.6276 | 67.7228 | 42.5497 | 27.0459 | 40.5281 | 0.0060 | 0.0021 |
| Tb927.9.12290 | 590.8661 | 679.7580 | 696.1908 | 876.0464 | 917.5566 | 876.5277 | -0.4420 | 2.9245 |
| Tb927.9.12300 | 46.7769 | 43.2355 | 29.7980 | 50.9006 | 58.7664 | 63.8102 | -0.5286 | 0.4480 |
| Tb927.9.12310 | 76.3202 | 91.2749 | 94.8120 | 98.2222 | 117.1988 | 90.1103 | -0.2219 | 0.2079 |
| Tb927.9.12320 | 22.1575 | 4.8039 | 8.1267 | 27.8362 | 16.0272 | 26.7313 | -1.0042 | 0.4638 |
| Tb927.9.12340 | 81.2441 | 98.4808 | 65.0139 | 150.7134 | 161.9414 | 150.4713 | -0.9153 | 2.1852 |
| Tb927.9.12360 | 9.8478 | 14.4118 | 73.1407 | 76.7485 | 42.4053 | 43.9773 | -0.7582 | 0.3850 |
| Tb927.9.12400 | 312.6666 | 336.2761 | 352.1588 | 270.4092 | 240.0740 | 256.5342 | 0.3839 | 1.1466 |
| Tb927.9.12430 | 51.7008 | 91.2749 | 54.1783 | 38.9707 | 84.8105 | 80.1939 | -0.0465 | 0.0205 |
| Tb927.9.12440 | 292.9711 | 192.1578 | 208.5863 | 207.9765 | 223.0451 | 221.1799 | 0.0897 | 0.0987 |
| Tb927.9.12490 | 265.8897 | 372.3056 | 452.3885 | 333.2396 | 328.8913 | 301.8049 | 0.1754 | 0.2656 |
| Tb927.9.12500 | 339.7480 | 338.6780 | 344.0320 | 311.3683 | 310.1929 | 323.7935 | 0.1131 | 0.2051 |

| | | | | | | | | |
|---|---|---|---|---|---|---|---|---|
| Tb927.9.12510 | 172.3359 | 64.8532 | 119.1922 | 812.0230 | 729.9050 | 904.5524 | -2.7812 | 27.7904 |
| Tb927.9.12550 | 9.8478 | 12.0099 | 32.5070 | 23.4620 | 5.6763 | 18.1083 | 0.1952 | 0.0503 |
| Tb927.9.12570 | 34.4672 | 7.2059 | 35.2159 | 20.6784 | 4.0068 | 10.7787 | 1.1151 | 0.4839 |
| Tb927.9.12590 | 19.6955 | 4.8039 | 32.5070 | 19.0877 | 5.3424 | 14.6591 | 0.5379 | 0.1697 |
| Tb927.9.12610 | 19.6955 | 14.4118 | 21.6713 | 18.2924 | 5.6763 | 18.9706 | 0.3791 | 0.1237 |
| Tb927.9.12630 | 22.1575 | 28.8237 | 27.0891 | 17.4971 | 5.0085 | 13.3656 | 1.1269 | 0.6416 |
| Tb927.9.12670 | 71.3963 | 81.6670 | 70.4318 | 104.9824 | 101.1716 | 103.0448 | -0.4666 | 0.6086 |
| Tb927.9.12680 | 160.0262 | 69.6572 | 189.6239 | 155.8830 | 119.5361 | 131.0696 | 0.0406 | 0.0228 |
| Tb927.9.12690 | 546.5511 | 432.3549 | 606.7966 | 612.7950 | 574.9755 | 677.7676 | -0.2363 | 0.5959 |
| Tb927.9.12700 | 71.3963 | 124.9025 | 37.9248 | 89.8713 | 71.1207 | 93.1284 | -0.1096 | 0.0580 |
| Tb927.9.12720 | 41.8530 | 62.4513 | 108.3565 | 80.7251 | 50.7528 | 41.3904 | 0.2930 | 0.1761 |
| Tb927.9.12730 | 108.3255 | 81.6670 | 24.3802 | 159.0643 | 132.2243 | 103.9071 | -0.8750 | 0.9645 |
| Tb927.9.12810 | 17.2336 | 14.4118 | 37.9248 | 21.4737 | 0.3339 | 3.4492 | 1.4606 | 0.4730 |
| Tb927.9.12820 | 118.1732 | 136.9124 | 89.3941 | 97.4269 | 115.5293 | 97.8710 | 0.1515 | 0.1336 |
| Tb927.9.12830 | 632.7191 | 624.5127 | 807.2562 | 516.5612 | 432.4002 | 629.9099 | 0.3862 | 1.1046 |
| Tb927.9.12850 | 839.5223 | 996.8183 | 701.6086 | 561.4968 | 558.2805 | 497.1158 | 0.6519 | 4.0426 |
| Tb927.9.12900 | 76.3202 | 98.4808 | 132.7368 | 46.5263 | 84.4766 | 54.3249 | 0.7252 | 0.8748 |
| Tb927.9.12930 | 54.1627 | 64.8532 | 48.7604 | 48.9123 | 45.0765 | 54.7560 | 0.1775 | 0.1123 |
| Tb927.9.12950 | 68.9344 | 74.4611 | 16.2535 | 98.2222 | 82.8071 | 78.4693 | -0.6909 | 0.5775 |
| Tb927.9.12980 | 27.0814 | 91.2749 | 148.9902 | 46.1286 | 67.7817 | 100.8891 | 0.3120 | 0.1603 |
| Tb927.9.12990 | 667.1863 | 850.2980 | 845.1810 | 575.0173 | 685.4963 | 729.9367 | 0.2469 | 0.6988 |
| Tb927.9.13010 | 14.7717 | 14.4118 | 5.4178 | 6.7602 | 15.0255 | 7.7607 | 0.2328 | 0.0571 |
| Tb927.9.13020 | 96.0157 | 177.7459 | 279.0181 | 187.2982 | 249.4231 | 241.0128 | -0.2984 | 0.2902 |
| Tb927.9.13030 | 329.9002 | 199.3637 | 232.9666 | 203.9999 | 233.7299 | 263.0014 | 0.1219 | 0.1336 |
| Tb927.9.13070 | 248.6562 | 360.2958 | 322.3607 | 376.1870 | 421.0476 | 428.5630 | -0.3964 | 1.0840 |
| Tb927.9.13110 | 384.0630 | 297.8445 | 335.9053 | 273.5905 | 367.2898 | 294.4753 | 0.1208 | 0.1696 |
| Tb927.9.13120 | 9.8478 | 12.0099 | 24.3802 | 74.7602 | 66.4461 | 67.6905 | -2.1929 | 3.4830 |
| Tb927.9.13130 | 241.2703 | 93.6769 | 78.5585 | 161.0526 | 136.2311 | 163.8369 | -0.1542 | 0.0981 |
| Tb927.9.13150 | 36.9291 | 57.6473 | 35.2159 | 55.2748 | 45.7443 | 84.5054 | -0.5093 | 0.3801 |
| Tb927.9.13225 | 59.0866 | 52.8434 | 46.0515 | 94.6432 | 62.1054 | 78.0381 | -0.5683 | 0.5815 |
| Tb927.9.13250 | 160.0262 | 158.5301 | 184.2061 | 161.0526 | 199.3382 | 156.9385 | -0.0441 | 0.0382 |
| Tb927.9.13280 | 260.9659 | 252.2070 | 232.9666 | 202.4093 | 266.1181 | 186.6879 | 0.1869 | 0.2593 |
| Tb927.9.13310 | 51.7008 | 60.0493 | 27.0891 | 19.0877 | 23.7069 | 21.1263 | 1.1242 | 1.1230 |
| Tb927.9.13330 | 206.8031 | 45.6375 | 92.1031 | 46.1286 | 94.1597 | 103.9071 | 0.4969 | 0.3239 |
| Tb927.9.13340 | 150.1785 | 98.4808 | 116.4833 | 346.7601 | 334.5676 | 278.9540 | -1.3955 | 7.2546 |
| Tb927.9.13380 | 22.1575 | 98.4808 | 59.5961 | 53.6842 | 43.4070 | 35.7854 | 0.4411 | 0.2589 |
| Tb927.9.1340 | 22.1575 | 57.6473 | 65.0139 | 86.6900 | 53.4240 | 93.5595 | -0.6931 | 0.5840 |
| Tb927.9.13430 | 46.7769 | 38.4316 | 70.4318 | 349.5437 | 297.5047 | 280.6786 | -2.5870 | 16.8051 |
| Tb927.9.13470 | 32.0052 | 28.8237 | 13.5446 | 15.1111 | 12.6882 | 17.2460 | 0.7324 | 0.3927 |
| Tb927.9.13490 | 39.3911 | 16.8138 | 32.5070 | 15.9064 | 44.4087 | 25.8690 | 0.0364 | 0.0119 |
| Tb927.9.13520 | 290.5092 | 228.1873 | 325.0696 | 312.5613 | 320.5438 | 339.7461 | -0.2082 | 0.3801 |
| Tb927.9.13580 | 420.9921 | 422.7471 | 357.5766 | 444.9822 | 460.1139 | 469.5222 | -0.1924 | 0.4751 |
| Tb927.9.13610 | 1514.0944 | 1297.0648 | 1148.5793 | 1585.8706 | 1490.1948 | 1481.8620 | -0.2018 | 0.7967 |
| Tb927.9.13630 | 105.8635 | 136.9124 | 65.0139 | 95.4386 | 96.4970 | 169.0107 | -0.2238 | 0.1624 |
| Tb927.9.13650 | 2.4619 | 4.8039 | 2.7089 | 8.3509 | 15.6933 | 15.0902 | -1.9645 | 0.7341 |
| Tb927.9.13655 | 4.9239 | 12.0099 | 16.2535 | 16.3041 | 24.3747 | 16.3837 | -0.7925 | 0.3301 |
| Tb927.9.13710 | 7.3858 | 12.0099 | 2.7089 | 9.5439 | 19.0323 | 19.8329 | -1.1149 | 0.4276 |
| Tb927.9.13770 | 17.2336 | 4.8039 | 2.7089 | 9.9415 | 7.6797 | 6.4672 | 0.0474 | 0.0089 |
| Tb927.9.13780 | 1450.0839 | 1414.7614 | 1349.0389 | 1134.9234 | 1163.6408 | 1104.1748 | 0.3088 | 2.4671 |
| Tb927.9.13785 | 12.3097 | 26.4217 | 2.7089 | 105.7777 | 68.1156 | 110.3744 | -2.7510 | 4.7089 |
| Tb927.9.13795 | 19.6955 | 24.0197 | 32.5070 | 79.9298 | 74.1258 | 84.0742 | -1.6503 | 2.8921 |
| Tb927.9.13820 | 32.0052 | 19.2158 | 21.6713 | 78.7368 | 75.1275 | 73.2955 | -1.6386 | 2.7360 |
| Tb927.9.13860 | 24.6194 | 24.0197 | 35.2159 | 79.1345 | 71.7885 | 86.2300 | -1.5063 | 2.5450 |
| Tb927.9.1390 | 216.6509 | 225.7854 | 232.9666 | 90.6666 | 107.5157 | 73.2955 | 1.3120 | 5.8713 |
| Tb927.9.13920 | 32.0052 | 28.8237 | 24.3802 | 81.5204 | 66.7800 | 84.0742 | -1.4431 | 2.3552 |
| Tb927.9.13990 | 9.8478 | 4.8039 | 32.5070 | 1125.7772 | 1146.2780 | 1159.7931 | -6.2392 | 63.2273 |
| Tb927.9.1400 | 157.5643 | 84.0690 | 121.9011 | 81.1228 | 62.4393 | 43.5461 | 0.9566 | 1.4603 |
| Tb927.9.14030 | 68.9344 | 60.0493 | 75.8496 | 81.9181 | 43.0731 | 48.2888 | 0.2404 | 0.1560 |
| Tb927.9.14070 | 66.4724 | 79.2651 | 62.3050 | 48.9123 | 49.7511 | 83.2119 | 0.1978 | 0.1261 |
| Tb927.9.14080 | 3737.2281 | 2774.2775 | 3275.0764 | 1297.9643 | 1366.3180 | 1471.0833 | 1.2427 | 27.1647 |
| Tb927.9.1410 | 14.7717 | 60.0493 | 2.7089 | 9.1462 | 21.7035 | 19.8329 | 0.6220 | 0.2016 |
| Tb927.9.14100 | 219.1128 | 192.1578 | 186.9150 | 206.7835 | 204.0128 | 194.0174 | -0.0152 | 0.0143 |
| Tb927.9.14120 | 162.4882 | 141.7163 | 124.6100 | 143.1578 | 136.8989 | 118.5662 | 0.1068 | 0.1028 |
| Tb927.9.14160 | 228.9606 | 208.9716 | 241.0933 | 124.4678 | 153.2600 | 153.4893 | 0.6537 | 1.8975 |
| Tb927.9.14170 | 320.0525 | 355.4918 | 306.1072 | 308.1870 | 375.3034 | 403.5563 | -0.1459 | 0.2401 |
| Tb927.9.14190 | 2.4619 | 2.4020 | 8.1267 | 19.0877 | 4.0068 | 6.8984 | -1.2256 | 0.3230 |
| Tb927.9.1420 | 61.5486 | 24.0197 | 62.3050 | 63.2280 | 60.1020 | 50.0134 | -0.2355 | 0.1339 |
| Tb927.9.14200 | 135.4068 | 156.1282 | 205.8774 | 183.7192 | 120.8717 | 191.8617 | 0.0012 | 0.0009 |
| Tb927.9.14220 | 354.5197 | 432.3549 | 300.6894 | 324.4911 | 352.9321 | 354.4052 | 0.0787 | 0.1085 |
| Tb927.9.14230 | 36.9291 | 21.6177 | 10.8357 | 27.8362 | 23.0391 | 15.0902 | 0.0791 | 0.0230 |

| | | | | | | | | |
|---|---|---|---|---|---|---|---|---|
| Tb927.9.14240 | 49.2388 | 14.4118 | 16.2535 | 12.7251 | 36.0612 | 21.1263 | 0.1933 | 0.0608 |
| Tb927.9.14280 | 22.1575 | 7.2059 | 16.2535 | 0.3977 | 0.3339 | 1.7246 | 4.2529 | 2.6830 |
| Tb927.9.14330 | 2321.6114 | 2214.6181 | 2039.8118 | 2024.8879 | 1928.9391 | 2044.5126 | 0.1336 | 0.6666 |
| Tb927.9.14400 | 2.4619 | 12.0099 | 2.7089 | 10.3392 | 17.0289 | 17.2460 | -1.3595 | 0.4991 |
| Tb927.9.14410 | 448.0735 | 417.9431 | 593.2521 | 627.5085 | 614.3756 | 491.9420 | -0.2517 | 0.5529 |
| Tb927.9.14420 | 64.0105 | 100.8828 | 37.9248 | 25.4503 | 29.7171 | 36.6477 | 1.1502 | 1.3498 |
| Tb927.9.14480 | 157.5643 | 175.3439 | 211.2953 | 288.7016 | 209.6891 | 310.4279 | -0.5731 | 1.2646 |
| Tb927.9.1470 | 22.1575 | 12.0099 | 27.0891 | 18.2924 | 24.7086 | 19.8329 | -0.0453 | 0.0143 |
| Tb927.9.14990 | 54.1627 | 69.6572 | 16.2535 | 61.6374 | 49.0833 | 41.8215 | -0.1140 | 0.0469 |
| Tb927.9.1500 | 61.5486 | 28.8237 | 111.0655 | 109.3567 | 97.1648 | 89.2480 | -0.5638 | 0.4798 |
| Tb927.9.15000 | 34.4672 | 72.0592 | 70.4318 | 99.4152 | 104.8445 | 64.2413 | -0.6047 | 0.5814 |
| Tb927.9.15010 | 32.0052 | 9.6079 | 40.6337 | 33.8012 | 11.0187 | 22.8509 | 0.2766 | 0.0936 |
| Tb927.9.15020 | 113.2493 | 69.6572 | 67.7228 | 44.5380 | 64.4427 | 42.6838 | 0.7242 | 0.8341 |
| Tb927.9.15030 | 29.5433 | 45.6375 | 32.5070 | 91.0643 | 86.8139 | 74.5889 | -1.2261 | 1.9630 |
| Tb927.9.15050 | 125.5590 | 232.9913 | 108.3565 | 227.0642 | 178.6364 | 205.2273 | -0.3829 | 0.4690 |
| Tb927.9.15060 | 39.3911 | 28.8237 | 48.7604 | 196.8420 | 221.3756 | 163.4058 | -2.3229 | 9.6875 |
| Tb927.9.15070 | 337.2861 | 439.5609 | 338.6142 | 460.8887 | 503.5209 | 423.8203 | -0.3143 | 0.8316 |
| Tb927.9.15080 | 620.4094 | 708.5817 | 511.9846 | 710.6195 | 671.4725 | 758.8237 | -0.2151 | 0.5837 |
| Tb927.9.15090 | 7.3858 | 31.2256 | 2.7089 | 14.3158 | 27.7137 | 20.6952 | -0.5877 | 0.1931 |
| Tb927.9.1520 | 546.5511 | 309.8544 | 422.5905 | 290.6899 | 290.4928 | 324.6558 | 0.4975 | 1.2779 |
| Tb927.9.15240 | 36.9291 | 76.8631 | 48.7604 | 31.0175 | 38.3985 | 25.0067 | 0.7840 | 0.6951 |
| Tb927.9.15260 | 64.0105 | 91.2749 | 43.3426 | 98.6198 | 71.4546 | 78.9004 | -0.3189 | 0.2542 |
| Tb927.9.15270 | 83.7060 | 21.6177 | 59.5961 | 48.1169 | 43.4070 | 62.0856 | 0.1009 | 0.0421 |
| Tb927.9.15330 | 46.7769 | 74.4611 | 70.4318 | 34.9941 | 70.1190 | 32.3362 | 0.4757 | 0.3351 |
| Tb927.9.15380 | 480.0787 | 533.2378 | 663.6838 | 456.1167 | 440.4138 | 444.5155 | 0.3203 | 1.0155 |
| Tb927.9.1540 | 19.6955 | 76.8631 | 21.6713 | 67.6023 | 47.0799 | 49.5822 | -0.4660 | 0.2513 |
| Tb927.9.15420 | 61.5486 | 31.2256 | 32.5070 | 102.9941 | 98.5004 | 102.6137 | -1.2760 | 2.2741 |
| Tb927.9.15520 | 4.9239 | 12.0099 | 5.4178 | 7.5556 | 4.3407 | 3.4492 | 0.5492 | 0.1254 |
| Tb927.9.15530 | 17.2336 | 16.8138 | 27.0891 | 46.5263 | 66.1122 | 75.4512 | -1.6298 | 2.0920 |
| Tb927.9.15600 | 12.3097 | 21.6177 | 35.2159 | 59.6491 | 47.4138 | 53.8937 | -1.2298 | 1.2263 |
| Tb927.9.15630 | 93.5538 | 84.0690 | 48.7604 | 97.4269 | 85.4783 | 109.5121 | -0.3624 | 0.3484 |
| Tb927.9.15820 | 2.4619 | 4.8039 | 2.7089 | 12.3275 | 16.3611 | 5.1738 | -1.7588 | 0.5616 |
| Tb927.9.15829 | 59.0866 | 269.0209 | 211.2953 | 398.4559 | 342.9151 | 363.0282 | -1.0339 | 0.7604 |
| Tb927.9.1590 | 19.6955 | 4.8039 | 27.0891 | 29.4269 | 21.0357 | 18.5394 | -0.4317 | 0.1603 |
| Tb927.9.15905 | 61.5486 | 24.0197 | 29.7980 | 23.4620 | 56.4291 | 55.1872 | -0.2265 | 0.0966 |
| Tb927.9.15940 | 14.7717 | 14.4118 | 16.2535 | 0.3977 | 0.3339 | 0.4311 | 5.2978 | 3.6086 |
| Tb927.9.15980 | 68.9344 | 52.8434 | 78.5585 | 60.0468 | 56.7630 | 46.9953 | 0.2861 | 0.2243 |
| Tb927.9.16060 | 24.6194 | 14.4118 | 21.6713 | 40.5614 | 33.3900 | 43.9773 | -0.9601 | 0.7460 |
| Tb927.9.16070 | 54.1627 | 122.5006 | 67.7228 | 84.7017 | 36.0612 | 102.1825 | 0.1370 | 0.0641 |
| Tb927.9.1610 | 27.0814 | 31.2256 | 21.6713 | 55.6725 | 30.0510 | 51.7380 | -0.7753 | 0.5714 |
| Tb927.9.16410 | 49.2388 | 4.8039 | 29.7980 | 38.9707 | 31.7205 | 16.3837 | -0.0584 | 0.0151 |
| Tb927.9.16460 | 73.8583 | 156.1282 | 48.7604 | 29.8245 | 20.3679 | 16.8148 | 2.0608 | 3.5681 |
| Tb927.9.1660 | 113.2493 | 93.6769 | 97.5209 | 56.4678 | 47.0799 | 87.5234 | 0.6750 | 0.8407 |
| Tb927.9.1670 | 270.8136 | 336.2761 | 484.8955 | 242.5730 | 318.8743 | 208.6765 | 0.5003 | 0.9586 |
| Tb927.9.1680 | 140.3307 | 175.3439 | 232.9666 | 165.4268 | 170.9567 | 129.3450 | 0.2321 | 0.2734 |
| Tb927.9.16950 | 46.7769 | 36.0296 | 40.6337 | 3.9766 | 0.6678 | 7.7607 | 3.3368 | 3.7591 |
| Tb927.9.17670 | 76.3202 | 91.2749 | 37.9248 | 32.2105 | 15.6933 | 21.1263 | 1.5811 | 2.1133 |
| Tb927.9.17760 | 920.7663 | 1155.3485 | 937.2841 | 257.2864 | 368.2915 | 335.4346 | 1.6487 | 21.2333 |
| Tb927.9.1780 | 22.1575 | 28.8237 | 21.6713 | 2.7836 | 14.3577 | 11.6410 | 1.3343 | 0.7137 |
| Tb927.9.1880 | 44.3150 | 28.8237 | 48.7604 | 6.3626 | 10.0170 | 9.0541 | 2.2553 | 3.1316 |
| Tb927.9.1920 | 9.8478 | 7.2059 | 10.8357 | 64.4210 | 36.3951 | 31.4739 | -2.2517 | 2.1828 |
| Tb927.9.1950 | 356.9816 | 372.3056 | 360.2855 | 155.8830 | 212.6942 | 190.9994 | 0.9606 | 5.1400 |
| Tb927.9.1970 | 125.5590 | 211.3735 | 75.8496 | 167.8128 | 211.0247 | 195.3109 | -0.4703 | 0.5499 |
| Tb927.9.1980 | 56.6247 | 170.5400 | 105.6476 | 155.4853 | 150.9227 | 145.7287 | -0.4401 | 0.4526 |
| Tb927.9.2010 | 41.8530 | 12.0099 | 54.1783 | 131.2280 | 140.5718 | 107.7875 | -1.8263 | 3.5681 |
| Tb927.9.2030 | 228.9606 | 144.1183 | 124.6100 | 242.9706 | 209.0213 | 205.6585 | -0.3992 | 0.6073 |
| Tb927.9.2055 | 56.6247 | 74.4611 | 113.7744 | 152.3040 | 110.1869 | 108.6498 | -0.6060 | 0.7577 |
| Tb927.9.2060 | 585.9422 | 480.3944 | 430.7172 | 457.7074 | 431.3985 | 438.0483 | 0.1755 | 0.3899 |
| Tb927.9.2100 | 98.4777 | 100.8828 | 138.1546 | 146.3391 | 101.1716 | 117.7039 | -0.1167 | 0.0939 |
| Tb927.9.2120 | 366.8294 | 384.3155 | 338.6142 | 563.8828 | 572.6382 | 608.7836 | -0.6778 | 4.6466 |
| Tb927.9.2140 | 164.9501 | 175.3439 | 70.4318 | 230.6432 | 199.3382 | 224.6291 | -0.6657 | 1.0983 |
| Tb927.9.2220 | 216.6509 | 189.7558 | 167.9526 | 220.3040 | 251.7604 | 226.3537 | -0.2806 | 0.4949 |
| Tb927.9.2240 | 113.2493 | 31.2256 | 78.5585 | 74.3625 | 75.4614 | 103.9071 | -0.1875 | 0.1045 |
| Tb927.9.2250 | 17.2336 | 19.2158 | 8.1267 | 13.5205 | 6.6780 | 3.8803 | 0.8944 | 0.3278 |
| Tb927.9.2260 | 71.3963 | 21.6177 | 46.0515 | 439.8127 | 299.1742 | 369.4954 | -2.9976 | 17.1848 |
| Tb927.9.2280 | 56.6247 | 33.6276 | 16.2535 | 72.7719 | 43.7409 | 74.1578 | -0.8309 | 0.6676 |
| Tb927.9.2290 | 9.8478 | 31.2256 | 83.9763 | 31.8129 | 42.7392 | 55.6183 | -0.0673 | 0.0206 |
| Tb927.9.2310 | 49.2388 | 21.6177 | 13.5446 | 68.0000 | 80.8038 | 69.8463 | -1.3650 | 1.6103 |
| Tb927.9.2350 | 2.4619 | 2.4020 | 16.2535 | 2.3860 | 5.0085 | 3.0180 | 0.9962 | 0.2280 |
| Tb927.9.2450 | 29.5433 | 91.2749 | 78.5585 | 30.2222 | 15.3594 | 40.0969 | 1.2214 | 1.1272 |

| | | | | | | | | |
|---|---|---|---|---|---|---|---|---|
| Tb927.9.2470 | 51.7008 | 55.2454 | 67.7228 | 147.1344 | 121.2056 | 154.3516 | -1.2780 | 3.3160 |
| Tb927.9.2490 | 71.3963 | 52.8434 | 73.1407 | 151.9064 | 129.5531 | 147.4532 | -1.1226 | 2.8079 |
| Tb927.9.2550 | 504.6981 | 494.8062 | 566.1629 | 360.2805 | 410.3629 | 347.0756 | 0.4842 | 2.1906 |
| Tb927.9.2560 | 96.0157 | 93.6769 | 43.3426 | 49.3099 | 54.4257 | 37.0789 | 0.7307 | 0.7580 |
| Tb927.9.2580 | 135.4068 | 196.9617 | 170.6615 | 106.9707 | 152.2583 | 131.0696 | 0.3655 | 0.5109 |
| Tb927.9.2600 | 9.8478 | 40.8335 | 16.2535 | 17.0994 | 4.6746 | 19.8329 | 0.6951 | 0.2523 |
| Tb927.9.2620 | 54.1627 | 52.8434 | 24.3802 | 50.9006 | 38.7324 | 30.1805 | 0.1393 | 0.0630 |
| Tb927.9.2670 | 361.9055 | 386.7175 | 297.9805 | 238.5964 | 219.0383 | 303.5295 | 0.4624 | 1.1758 |
| Tb927.9.2700 | 315.1286 | 136.9124 | 235.6755 | 26.6433 | 47.7477 | 31.9051 | 2.6892 | 11.8236 |
| Tb927.9.2730 | 381.6010 | 377.1096 | 219.4220 | 377.7776 | 304.1827 | 379.4119 | -0.1139 | 0.1300 |
| Tb927.9.2811 | 438.2257 | 477.9924 | 522.8203 | 409.9881 | 402.6832 | 431.1499 | 0.2093 | 0.5608 |
| Tb927.9.2815 | 14.7717 | 19.2158 | 8.1267 | 25.0526 | 24.3747 | 9.0541 | -0.4677 | 0.1612 |
| Tb927.9.2840 | 12.3097 | 24.0197 | 16.2535 | 21.0760 | 20.3679 | 10.3476 | 0.0222 | 0.0061 |
| Tb927.9.2845 | 487.4645 | 480.3944 | 528.2381 | 413.9647 | 397.3408 | 451.8450 | 0.2438 | 0.7262 |
| Tb927.9.2853 | 524.3937 | 514.0220 | 522.8203 | 382.9472 | 386.6560 | 424.6826 | 0.3869 | 1.6719 |
| Tb927.9.2855 | 428.3779 | 516.4240 | 520.1114 | 371.4150 | 393.3340 | 440.2040 | 0.2816 | 0.7985 |
| Tb927.9.2860 | 17.2336 | 21.6177 | 8.1267 | 22.6667 | 23.3730 | 11.2099 | -0.2781 | 0.0897 |
| Tb927.9.2861 | 492.3884 | 499.6102 | 536.3649 | 406.4092 | 404.0188 | 446.2401 | 0.2820 | 0.9563 |
| Tb927.9.2865 | 14.7717 | 31.2256 | 24.3802 | 28.6316 | 22.7052 | 11.2099 | 0.1690 | 0.0556 |
| Tb927.9.2871 | 14.7717 | 14.4118 | 13.5446 | 25.4503 | 23.7069 | 8.6230 | -0.4370 | 0.1513 |
| Tb927.9.2875 | 435.7638 | 499.6102 | 533.6560 | 373.8010 | 394.3357 | 434.1679 | 0.2883 | 0.8594 |
| Tb927.9.2881 | 9.8478 | 9.6079 | 16.2535 | 27.4386 | 21.3696 | 9.4853 | -0.7162 | 0.2792 |
| Tb927.9.2885 | 487.4645 | 451.5707 | 465.9331 | 409.9881 | 407.6917 | 425.5449 | 0.1766 | 0.4608 |
| Tb927.9.2891 | 91.0919 | 105.6868 | 100.2298 | 150.3157 | 136.5650 | 102.1825 | -0.3902 | 0.4842 |
| Tb927.9.2940 | 4.9239 | 31.2256 | 5.4178 | 0.3977 | 4.0068 | 0.4311 | 3.0822 | 1.2232 |
| Tb927.9.3010 | 83.7060 | 84.0690 | 48.7604 | 108.1637 | 139.2362 | 89.6792 | -0.6341 | 0.7864 |
| Tb927.9.3030 | 196.9554 | 120.0986 | 200.4596 | 159.4619 | 132.5582 | 159.9566 | 0.1931 | 0.2096 |
| Tb927.9.3080 | 34.4672 | 55.2454 | 46.0515 | 52.4912 | 24.3747 | 51.3068 | 0.0861 | 0.0344 |
| Tb927.9.3100 | 297.8950 | 314.6583 | 184.2061 | 228.6549 | 213.3620 | 246.1866 | 0.2156 | 0.3015 |
| Tb927.9.3130 | 169.8740 | 165.7361 | 167.9526 | 173.7777 | 168.9533 | 172.0288 | -0.0317 | 0.0283 |
| Tb927.9.3170 | 61.5486 | 50.4414 | 8.1267 | 58.4561 | 20.0340 | 32.3362 | 0.1245 | 0.0377 |
| Tb927.9.3280 | 135.4068 | 108.0887 | 143.5724 | 60.4444 | 106.1801 | 85.3677 | 0.6160 | 0.8731 |
| Tb927.9.3340 | 3766.7714 | 4748.6984 | 4420.9468 | 524.5144 | 592.0043 | 678.6299 | 2.8497 | 133.2846 |
| Tb927.9.3370 | 332.3622 | 566.8654 | 444.2618 | 424.3039 | 477.8106 | 484.6124 | -0.0450 | 0.0503 |
| Tb927.9.3390 | 211.7270 | 213.7755 | 200.4596 | 118.5029 | 107.8496 | 125.8958 | 0.8312 | 2.9347 |
| Tb927.9.3440 | 418.5302 | 453.9727 | 582.4164 | 376.5846 | 466.4580 | 449.6893 | 0.1680 | 0.3125 |
| Tb927.9.3460 | 46.7769 | 201.7656 | 116.4833 | 95.4386 | 81.4716 | 91.4038 | 0.4458 | 0.3448 |
| Tb927.9.3470 | 177.2598 | 201.7656 | 195.0418 | 106.9707 | 116.5310 | 80.6250 | 0.9146 | 2.6638 |
| Tb927.9.3480 | 19.6955 | 62.4513 | 29.7980 | 25.8479 | 44.7426 | 32.3362 | 0.1242 | 0.0469 |
| Tb927.9.3540 | 150.1785 | 194.5597 | 151.6992 | 208.3742 | 241.7435 | 194.0174 | -0.3745 | 0.6713 |
| Tb927.9.3550 | 179.7218 | 129.7065 | 70.4318 | 226.6666 | 172.9601 | 244.0308 | -0.7550 | 1.2604 |
| Tb927.9.3560 | 4.9239 | 4.8039 | 43.3426 | 54.4795 | 48.0816 | 40.0969 | -1.4511 | 0.9070 |
| Tb927.9.3580 | 19.6955 | 9.6079 | 18.9624 | 67.6023 | 48.7494 | 51.7380 | -1.8068 | 2.2278 |
| Tb927.9.3590 | 22.1575 | 12.0099 | 16.2535 | 45.7310 | 70.1190 | 61.2233 | -1.8139 | 2.3271 |
| Tb927.9.3620 | 492.3884 | 324.2662 | 341.3231 | 465.6606 | 454.1037 | 551.8718 | -0.3446 | 0.8053 |
| Tb927.9.3630 | 4.9239 | 14.4118 | 5.4178 | 27.0409 | 13.6899 | 11.6410 | -1.0705 | 0.4194 |
| Tb927.9.3680 | 1179.2703 | 845.4941 | 1281.3161 | 361.4735 | 549.2652 | 694.5824 | 1.0418 | 4.7003 |
| Tb927.9.3760 | 408.6824 | 480.3944 | 368.4122 | 369.0291 | 549.9330 | 428.5630 | -0.0990 | 0.1298 |
| Tb927.9.3770 | 2.4619 | 9.6079 | 2.7089 | 3.1813 | 16.6950 | 1.2934 | -0.5151 | 0.0876 |
| Tb927.9.3800 | 172.3359 | 172.9420 | 165.2437 | 179.7426 | 146.9159 | 173.7534 | 0.0303 | 0.0257 |
| Tb927.9.3820 | 1491.9369 | 1844.7144 | 1736.4135 | 1093.9644 | 1264.4785 | 1331.3907 | 0.4593 | 3.2633 |
| Tb927.9.3840 | 280.6614 | 199.3637 | 254.6379 | 240.1870 | 213.0281 | 245.3243 | 0.0721 | 0.0819 |
| Tb927.9.3860 | 46.7769 | 72.0592 | 83.9763 | 146.7368 | 75.4614 | 97.4399 | -0.6586 | 0.7057 |
| Tb927.9.3870 | 388.9869 | 586.0811 | 392.7925 | 300.2338 | 305.8522 | 325.0870 | 0.5569 | 1.8428 |
| Tb927.9.3880 | 41.8530 | 38.4316 | 113.7744 | 28.6316 | 39.7341 | 24.5755 | 1.0522 | 0.9594 |
| Tb927.9.4050 | 93.5538 | 120.0986 | 89.3941 | 83.9064 | 92.4902 | 77.6070 | 0.2563 | 0.2583 |
| Tb927.9.4080 | 2.4619 | 24.0197 | 5.4178 | 0.7953 | 0.3339 | 0.4311 | 4.3707 | 1.9261 |
| Tb927.9.4200 | 430.8399 | 341.0800 | 314.2340 | 324.0934 | 408.6934 | 302.6672 | 0.0693 | 0.0821 |
| Tb927.9.4290 | 32.0052 | 26.4217 | 5.4178 | 40.5614 | 41.7375 | 40.0969 | -0.9250 | 0.6086 |
| Tb927.9.4300 | 100.9396 | 88.8730 | 173.3705 | 50.5029 | 52.4223 | 85.3677 | 0.9451 | 1.3710 |
| Tb927.9.4350 | 556.3989 | 672.5521 | 866.8523 | 501.4501 | 576.9789 | 525.1405 | 0.3839 | 1.1954 |
| Tb927.9.4360 | 98.4777 | 124.9025 | 108.3565 | 152.7017 | 180.6398 | 167.7173 | -0.5944 | 1.2081 |
| Tb927.9.4390 | 73.8583 | 69.6572 | 178.7883 | 163.0409 | 175.9652 | 183.2387 | -0.7049 | 0.9566 |
| Tb927.9.4420 | 103.4016 | 50.4414 | 89.3941 | 73.5672 | 49.0833 | 43.9773 | 0.5436 | 0.4891 |
| Tb927.9.4450 | 1447.6220 | 1287.4569 | 1435.7241 | 1153.6135 | 1057.1268 | 1214.9803 | 0.2838 | 1.6320 |
| Tb927.9.4520 | 91.0919 | 28.8237 | 51.4694 | 101.8011 | 62.4393 | 90.1103 | -0.5690 | 0.4593 |
| Tb927.9.4530 | 413.6063 | 384.3155 | 333.1964 | 274.7835 | 200.3399 | 290.5950 | 0.5654 | 1.6525 |
| Tb927.9.4560 | 29.5433 | 21.6177 | 8.1267 | 31.8129 | 45.4104 | 25.4378 | -0.7834 | 0.4450 |
| Tb927.9.4620 | 108.3255 | 187.3538 | 140.8635 | 273.1929 | 283.8148 | 244.0308 | -0.8744 | 2.7117 |
| Tb927.9.4630 | 339.7480 | 432.3549 | 479.4777 | 475.2045 | 445.7562 | 407.0055 | -0.0874 | 0.1316 |

| | | | | | | | | |
|---|---|---|---|---|---|---|---|---|
| Tb927.9.4755 | 147.7165 | 189.7558 | 222.1309 | 176.5613 | 193.9958 | 189.2748 | -0.0035 | 0.0030 |
| Tb927.9.4810 | 29.5433 | 72.0592 | 27.0891 | 36.9824 | 21.7035 | 25.8690 | 0.6131 | 0.3736 |
| Tb927.9.4850 | 243.7323 | 266.6189 | 254.6379 | 383.3448 | 320.5438 | 278.5228 | -0.3609 | 0.8069 |
| Tb927.9.4895 | 59.0866 | 153.7262 | 81.2674 | 252.9122 | 231.7265 | 235.8390 | -1.2881 | 3.4776 |
| Tb927.9.4900 | 2577.6534 | 2005.6465 | 2169.8397 | 1734.1980 | 1763.6587 | 1789.2719 | 0.3532 | 2.5814 |
| Tb927.9.4920 | 120.6352 | 76.8631 | 78.5585 | 101.4035 | 92.1563 | 71.1397 | 0.0613 | 0.0370 |
| Tb927.9.4930 | 418.5302 | 530.8358 | 400.9192 | 486.7366 | 455.7732 | 486.7682 | -0.0797 | 0.1304 |
| Tb927.9.4940 | 354.5197 | 341.0800 | 316.9429 | 186.1052 | 202.6772 | 188.8436 | 0.8101 | 4.4264 |
| Tb927.9.4960 | 59.0866 | 57.6473 | 24.3802 | 45.7310 | 71.1207 | 72.8643 | -0.4194 | 0.2879 |
| Tb927.9.4990 | 679.4960 | 759.0231 | 617.6323 | 114.5263 | 145.2464 | 90.5415 | 2.5505 | 35.8224 |
| Tb927.9.5000 | 627.7952 | 598.0910 | 704.3175 | 649.7775 | 582.3212 | 604.0409 | 0.0708 | 0.1420 |
| Tb927.9.5040 | 93.5538 | 252.2070 | 241.0933 | 124.0701 | 84.4766 | 136.2434 | 0.7674 | 1.0440 |
| Tb927.9.5170 | 169.8740 | 175.3439 | 105.6476 | 106.1754 | 130.8887 | 128.9138 | 0.3050 | 0.3700 |
| Tb927.9.5220 | 103.4016 | 208.9716 | 195.0418 | 148.7251 | 251.4265 | 224.1979 | -0.3005 | 0.3131 |
| Tb927.9.5320 | 44.3150 | 60.0493 | 27.0891 | 60.0468 | 20.0340 | 25.8690 | 0.3172 | 0.1410 |
| Tb927.9.5350 | 64.0105 | 69.6572 | 59.5961 | 41.7544 | 53.4240 | 43.5461 | 0.4784 | 0.4579 |
| Tb927.9.5370 | 130.4829 | 103.2848 | 124.6100 | 107.7660 | 86.8139 | 126.3269 | 0.1598 | 0.1420 |
| Tb927.9.5380 | 29.5433 | 60.0493 | 29.7980 | 38.9707 | 36.0612 | 53.0314 | -0.0941 | 0.0390 |
| Tb927.9.5390 | 36.9291 | 120.0986 | 70.4318 | 41.7544 | 20.7018 | 34.4920 | 1.2343 | 1.3128 |
| Tb927.9.5440 | 36.9291 | 84.0690 | 21.6713 | 23.4620 | 38.0646 | 39.2346 | 0.5090 | 0.2827 |
| Tb927.9.5490 | 204.3412 | 184.9518 | 105.6476 | 194.4560 | 230.3909 | 153.0582 | -0.2203 | 0.2230 |
| Tb927.9.5590 | 64.0105 | 40.8335 | 92.1031 | 34.9941 | 26.3781 | 31.4739 | 1.0802 | 1.3072 |
| Tb927.9.5620 | 610.5616 | 715.7876 | 544.4916 | 442.9939 | 393.6679 | 513.9306 | 0.4724 | 1.7981 |
| Tb927.9.5630 | 59.0866 | 67.2552 | 59.5961 | 99.0175 | 67.4478 | 84.5054 | -0.4306 | 0.4282 |
| Tb927.9.5710 | 361.9055 | 208.9716 | 273.6003 | 209.5672 | 217.7027 | 222.9045 | 0.3769 | 0.7103 |
| Tb927.9.5800 | 51.7008 | 48.0394 | 35.2159 | 78.3391 | 92.1563 | 88.3857 | -0.9352 | 1.3759 |
| Tb927.9.5890 | 7.3858 | 7.2059 | 29.7980 | 25.0526 | 44.4087 | 38.8035 | -1.3082 | 0.8304 |
| Tb927.9.5960 | 14.7717 | 26.4217 | 75.8496 | 48.5146 | 23.0391 | 25.8690 | 0.2556 | 0.0946 |
| Tb927.9.6010 | 103.4016 | 122.5006 | 108.3565 | 70.3859 | 74.4597 | 103.4760 | 0.4309 | 0.5208 |
| Tb927.9.6110 | 61.5486 | 4.8039 | 43.3426 | 26.6433 | 35.0595 | 31.9051 | 0.2248 | 0.0758 |
| Tb927.9.6130 | 177.2598 | 86.4710 | 181.4972 | 230.2455 | 189.9890 | 224.1979 | -0.5371 | 0.8495 |
| Tb927.9.6150 | 292.9711 | 350.6879 | 227.5487 | 136.3976 | 140.9057 | 145.2975 | 1.0468 | 4.8105 |
| Tb927.9.6210 | 36.9291 | 21.6177 | 5.4178 | 45.3333 | 17.0289 | 11.2099 | -0.1938 | 0.0520 |
| Tb927.9.6250 | 228.9606 | 151.3242 | 322.3607 | 166.2221 | 135.5633 | 165.9927 | 0.5836 | 1.0156 |
| Tb927.9.6270 | 64.0105 | 79.2651 | 56.8872 | 6.7602 | 3.3390 | 6.8984 | 3.5736 | 9.6626 |
| Tb927.9.6290 | 14.7717 | 12.0099 | 27.0891 | 24.2573 | 19.7001 | 16.8148 | -0.1846 | 0.0610 |
| Tb927.9.6320 | 103.4016 | 69.6572 | 113.7744 | 189.2865 | 240.7418 | 237.1324 | -1.2229 | 4.1326 |
| Tb927.9.6350 | 93.5538 | 117.6966 | 70.4318 | 98.6198 | 171.9584 | 117.7039 | -0.4602 | 0.5004 |
| Tb927.9.6390 | 140.3307 | 105.6868 | 81.2674 | 162.6432 | 155.9312 | 119.8597 | -0.4188 | 0.5331 |
| Tb927.9.6410 | 61.5486 | 40.8335 | 62.3050 | 84.3041 | 81.8055 | 71.5709 | -0.5334 | 0.5623 |
| Tb927.9.6440 | 295.4331 | 417.9431 | 400.9192 | 417.5437 | 369.9610 | 409.1612 | -0.1032 | 0.1567 |
| Tb927.9.6460 | 201.8793 | 196.9617 | 143.5724 | 31.8129 | 20.3679 | 12.9345 | 3.0578 | 14.3208 |
| Tb927.9.6470 | 246.1942 | 278.6287 | 208.5863 | 196.0467 | 138.9023 | 181.5141 | 0.5092 | 1.0976 |
| Tb927.9.6510 | 300.3569 | 403.5313 | 406.3370 | 463.2746 | 430.3968 | 466.5041 | -0.2937 | 0.7673 |
| Tb927.9.6530 | 41.8530 | 19.2158 | 54.1783 | 62.4327 | 46.4121 | 54.3249 | -0.5097 | 0.3555 |
| Tb927.9.6560 | 44.3150 | 129.7065 | 70.4318 | 153.0993 | 110.1869 | 93.5595 | -0.5427 | 0.4976 |
| Tb927.9.6660 | 179.7218 | 168.1380 | 243.8022 | 177.7543 | 160.2719 | 208.6765 | 0.1114 | 0.1150 |
| Tb927.9.6710 | 556.3989 | 528.4338 | 530.9470 | 500.6547 | 438.0765 | 528.1586 | 0.1403 | 0.3203 |
| Tb927.9.6720 | 283.1233 | 321.8642 | 344.0320 | 339.9998 | 342.2473 | 317.7574 | -0.0771 | 0.1138 |
| Tb927.9.6880 | 608.0997 | 742.2093 | 511.9846 | 531.6723 | 553.9398 | 593.6933 | 0.1517 | 0.3177 |
| Tb927.9.6890 | 120.6352 | 36.0296 | 62.3050 | 42.5497 | 45.7443 | 58.6364 | 0.5766 | 0.4442 |
| Tb927.9.6910 | 91.0919 | 112.8927 | 113.7744 | 63.6257 | 115.8632 | 67.2594 | 0.3618 | 0.3355 |
| Tb927.9.6940 | 187.1076 | 108.0887 | 121.9011 | 85.8947 | 76.1292 | 94.4218 | 0.7035 | 1.2052 |
| Tb927.9.7000 | 329.9002 | 365.0997 | 330.4874 | 270.0116 | 278.4724 | 280.2474 | 0.3081 | 0.8535 |
| Tb927.9.7020 | 430.8399 | 415.5411 | 419.8816 | 369.8244 | 437.7426 | 438.9106 | 0.0226 | 0.0283 |
| Tb927.9.7060 | 78.7821 | 76.8631 | 54.1783 | 82.3158 | 67.4478 | 91.4038 | -0.1955 | 0.1468 |
| Tb927.9.7070 | 221.5748 | 439.5609 | 284.4359 | 374.5963 | 351.5965 | 381.9988 | -0.2270 | 0.3204 |
| Tb927.9.7100 | 68.9344 | 112.8927 | 40.6337 | 67.2046 | 76.1292 | 78.9004 | 0.0087 | 0.0045 |
| Tb927.9.7110 | 364.3674 | 266.6189 | 368.4122 | 412.3741 | 439.7460 | 367.7708 | -0.2902 | 0.6533 |
| Tb927.9.7170 | 78.7821 | 48.0394 | 24.3802 | 7.9532 | 8.0136 | 3.8803 | 2.9268 | 4.4368 |
| Tb927.9.7200 | 805.0551 | 811.8665 | 888.5236 | 1023.1808 | 905.2024 | 969.2249 | -0.2105 | 0.8482 |
| Tb927.9.7230 | 9.8478 | 12.0099 | 5.4178 | 1.9883 | 2.6712 | 1.2934 | 2.1932 | 0.8658 |
| Tb927.9.7270 | 36.9291 | 40.8335 | 24.3802 | 38.5731 | 58.7664 | 28.8870 | -0.3029 | 0.1558 |
| Tb927.9.7285 | 81.2441 | 187.3538 | 170.6615 | 75.9532 | 57.7647 | 114.6859 | 0.8236 | 1.0568 |
| Tb927.9.7390 | 12.3097 | 26.4217 | 8.1267 | 2.3860 | 1.0017 | 2.5869 | 2.9923 | 1.8592 |
| Tb927.9.7540 | 169.8740 | 182.5499 | 146.2813 | 129.2397 | 148.2515 | 169.4419 | 0.1607 | 0.1848 |
| Tb927.9.7550 | 445.6115 | 365.0997 | 455.0975 | 414.7600 | 403.3510 | 390.6218 | 0.0648 | 0.1026 |
| Tb927.9.7650 | 9.8478 | 14.4118 | 51.4694 | 29.0292 | 52.4223 | 42.6838 | -0.7294 | 0.3805 |
| Tb927.9.7710 | 7.3858 | 2.4020 | 2.7089 | 13.1228 | 17.6967 | 7.3295 | -1.6069 | 0.5555 |
| Tb927.9.7720 | 1499.3227 | 1450.7910 | 1194.6308 | 1373.5198 | 1344.9484 | 1316.7317 | 0.0401 | 0.0908 |

| | | | | | | | | |
|---|---|---|---|---|---|---|---|---|
| Tb927.9.7740 | 379.1391 | 374.7076 | 428.0083 | 423.1109 | 393.3340 | 377.6873 | -0.0165 | 0.0207 |
| Tb927.9.7760 | 201.8793 | 300.2465 | 197.7507 | 207.9765 | 172.9601 | 188.8436 | 0.2998 | 0.4699 |
| Tb927.9.7770 | 659.8005 | 722.9935 | 717.8621 | 560.3038 | 513.5379 | 585.9326 | 0.3402 | 1.5667 |
| Tb927.9.7800 | 24.6194 | 64.8532 | 127.3189 | 149.5204 | 77.1309 | 101.3202 | -0.6037 | 0.4390 |
| Tb927.9.7810 | 66.4724 | 24.0197 | 10.8357 | 20.6784 | 14.3577 | 29.3182 | 0.6630 | 0.3049 |
| Tb927.9.7820 | 253.5800 | 232.9913 | 335.9053 | 330.0583 | 278.4724 | 353.5429 | -0.2289 | 0.3822 |
| Tb927.9.7910 | 7.3858 | 16.8138 | 18.9624 | 18.2924 | 13.0221 | 9.9164 | 0.0610 | 0.0151 |
| Tb927.9.7940 | 9.8478 | 14.4118 | 21.6713 | 9.5439 | 11.6865 | 10.7787 | 0.5133 | 0.1882 |
| Tb927.9.7960 | 145.2546 | 165.7361 | 167.9526 | 135.6023 | 169.6211 | 137.9680 | 0.1102 | 0.1117 |
| Tb927.9.7980 | 83.7060 | 129.7065 | 29.7980 | 46.1286 | 126.8819 | 62.9479 | 0.0475 | 0.0168 |
| Tb927.9.8000 | 64.0105 | 100.8828 | 29.7980 | 58.8538 | 33.7239 | 42.2527 | 0.5377 | 0.3713 |
| Tb927.9.8040 | 593.3280 | 542.8456 | 636.5947 | 669.6605 | 709.8710 | 532.9012 | -0.1111 | 0.2065 |
| Tb927.9.8100 | 24.6194 | 48.0394 | 32.5070 | 40.1637 | 34.7256 | 58.6364 | -0.3399 | 0.1920 |
| Tb927.9.8130 | 29.5433 | 62.4513 | 35.2159 | 46.1286 | 34.7256 | 57.7741 | -0.1180 | 0.0529 |
| Tb927.9.8160 | 2.4619 | 4.8039 | 2.7089 | 100.2105 | 80.1360 | 97.8710 | -4.7892 | 6.9796 |
| Tb927.9.8180 | 236.3464 | 146.5203 | 200.4596 | 188.8888 | 212.3603 | 153.4893 | 0.0704 | 0.0615 |
| Tb927.9.8190 | 388.9869 | 386.7175 | 425.2994 | 285.9180 | 268.4554 | 325.5181 | 0.4488 | 1.5785 |
| Tb927.9.8200 | 2486.5615 | 2839.1308 | 2535.5430 | 180.1403 | 336.5710 | 328.1050 | 3.2177 | 65.2583 |
| Tb927.9.8240 | 68.9344 | 81.6670 | 151.6992 | 59.2514 | 74.4597 | 74.1578 | 0.5340 | 0.5534 |
| Tb927.9.8250 | 509.6220 | 564.4634 | 303.3983 | 551.9530 | 400.6798 | 504.0142 | -0.0775 | 0.0819 |
| Tb927.9.8290 | 27.0814 | 12.0099 | 13.5446 | 5.9649 | 3.3390 | 7.7607 | 1.6339 | 0.8855 |
| Tb927.9.8320 | 9.8478 | 9.6079 | 5.4178 | 0.3977 | 2.0034 | 0.4311 | 3.1060 | 1.1604 |
| Tb927.9.8330 | 54.1627 | 60.0493 | 70.4318 | 192.4677 | 156.5990 | 194.0174 | -1.5592 | 5.6683 |
| Tb927.9.8350 | 182.1837 | 177.7459 | 197.7507 | 209.1695 | 175.9652 | 270.3310 | -0.2328 | 0.3084 |
| Tb927.9.8370 | 17.2336 | 21.6177 | 5.4178 | 0.7953 | 0.6678 | 4.3115 | 2.9676 | 1.4591 |
| Tb927.9.8380 | 29.5433 | 19.2158 | 35.2159 | 45.3333 | 74.7936 | 59.4987 | -1.1047 | 1.1535 |
| Tb927.9.8400 | 125.5590 | 45.6375 | 148.9902 | 55.2748 | 59.7681 | 35.7854 | 1.0804 | 1.3001 |
| Tb927.9.8410 | 44.3150 | 43.2355 | 48.7604 | 52.4912 | 45.4104 | 35.3543 | 0.0305 | 0.0142 |
| Tb927.9.8450 | 302.8189 | 338.6780 | 270.8913 | 366.2454 | 396.6730 | 377.2561 | -0.3195 | 0.8767 |
| Tb927.9.8490 | 160.0262 | 189.7558 | 154.4081 | 81.9181 | 117.5327 | 109.0809 | 0.7092 | 1.5186 |
| Tb927.9.8510 | 305.2808 | 312.2563 | 268.1824 | 193.6607 | 233.3960 | 195.7420 | 0.5085 | 1.5166 |
| Tb927.9.8520 | 105.8635 | 67.2552 | 46.0515 | 200.0233 | 244.7486 | 176.3403 | -1.4973 | 4.4208 |
| Tb927.9.8610 | 14.7717 | 43.2355 | 40.6337 | 78.7368 | 56.0952 | 55.6183 | -0.9517 | 0.8912 |
| Tb927.9.8620 | 120.6352 | 172.9420 | 192.3329 | 223.0876 | 216.7010 | 283.2655 | -0.5752 | 1.2126 |
| Tb927.9.8650 | 359.4435 | 372.3056 | 360.2855 | 163.0409 | 197.0009 | 222.9045 | 0.9062 | 4.6290 |
| Tb927.9.8740 | 7.3858 | 26.4217 | 29.7980 | 141.5672 | 121.8734 | 104.7694 | -2.5425 | 6.2674 |
| Tb927.9.8760 | 17.2336 | 24.0197 | 21.6713 | 5.9649 | 1.6695 | 0.4311 | 2.9631 | 1.9015 |
| Tb927.9.8810 | 22.1575 | 7.2059 | 40.6337 | 17.0994 | 49.0833 | 8.1918 | -0.0999 | 0.0230 |
| Tb927.9.8815 | 251.1181 | 213.7755 | 419.8816 | 201.2163 | 168.2855 | 181.0829 | 0.6807 | 1.5073 |
| Tb927.9.8820 | 68.9344 | 21.6177 | 48.7604 | 18.6900 | 19.0323 | 25.0067 | 1.1506 | 1.0160 |
| Tb927.9.8905 | 49.2388 | 105.6868 | 113.7744 | 68.7953 | 99.8360 | 79.7627 | 0.1098 | 0.0645 |
| Tb927.9.9000 | 841.9842 | 835.8862 | 625.7590 | 680.3973 | 830.0749 | 744.5958 | 0.0323 | 0.0465 |
| Tb927.9.9060 | 7.3858 | 7.2059 | 27.0891 | 47.3216 | 47.4138 | 66.8282 | -1.9788 | 2.0792 |
| Tb927.9.9080 | 140.3307 | 168.1380 | 119.1922 | 303.8127 | 220.7078 | 238.8570 | -0.8322 | 2.4124 |
| Tb927.9.9090 | 292.9711 | 562.0614 | 693.4818 | 485.1460 | 520.2159 | 444.5155 | 0.0931 | 0.0911 |
| Tb927.9.910 | 4.9239 | 28.8237 | 29.7980 | 11.9298 | 8.0136 | 16.3837 | 0.8065 | 0.3320 |
| Tb927.9.9115 | 423.4540 | 353.0899 | 525.5292 | 371.8127 | 481.1496 | 490.2174 | -0.0474 | 0.0544 |
| Tb927.9.9120 | 39.3911 | 38.4316 | 48.7604 | 40.1637 | 25.7103 | 37.5100 | 0.2914 | 0.1692 |
| Tb927.9.9140 | 78.7821 | 76.8631 | 70.4318 | 5.1696 | 13.0221 | 6.8984 | 3.1593 | 8.2580 |
| Tb927.9.9150 | 445.6115 | 300.2465 | 216.7131 | 176.5613 | 210.3569 | 172.8911 | 0.7836 | 1.9703 |
| Tb927.9.9190 | 450.5354 | 302.6485 | 501.1490 | 302.6197 | 304.5166 | 345.3510 | 0.3950 | 0.9214 |
| Tb927.9.920 | 12.3097 | 16.8138 | 5.4178 | 17.4971 | 33.7239 | 23.7132 | -1.1058 | 0.5766 |
| Tb927.9.9200 | 332.3622 | 218.5794 | 192.3329 | 217.1227 | 306.1861 | 266.8818 | -0.0868 | 0.0819 |
| Tb927.9.9230 | 128.0210 | 96.0789 | 97.5209 | 23.4620 | 8.3475 | 4.7426 | 3.1377 | 6.8735 |
| Tb927.9.9260 | 34.4672 | 33.6276 | 35.2159 | 15.1111 | 26.0442 | 40.5281 | 0.3402 | 0.1602 |
| Tb927.9.9280 | 110.7874 | 124.9025 | 127.3189 | 158.6666 | 183.9788 | 205.6585 | -0.5955 | 1.2508 |
| Tb927.9.9290 | 123.0971 | 129.7065 | 154.4081 | 221.4970 | 257.4367 | 269.0375 | -0.8800 | 3.0757 |
| Tb927.9.9310 | 1797.2177 | 1827.9006 | 1717.4511 | 1300.3503 | 1524.5865 | 1490.0539 | 0.3084 | 2.1442 |
| Tb927.9.9320 | 29.5433 | 19.2158 | 48.7604 | 354.7133 | 276.1351 | 233.2521 | -3.1645 | 16.5494 |
| Tb927.9.9380 | 12.3097 | 2.4020 | 16.2535 | 31.4152 | 25.0425 | 30.1805 | -1.5010 | 0.9417 |
| Tb927.9.9390 | 9.8478 | 28.8237 | 18.9624 | 30.6199 | 27.0459 | 27.1624 | -0.5549 | 0.2779 |
| Tb927.9.9400 | 19.6955 | 24.0197 | 18.9624 | 44.9357 | 41.0697 | 47.4265 | -1.0866 | 1.0085 |
| Tb927.9.9410 | 4.9239 | 4.8039 | 16.2535 | 32.6082 | 25.3764 | 29.3182 | -1.7724 | 1.1941 |
| Tb927.9.9450 | 686.8818 | 696.5718 | 723.2799 | 977.0522 | 879.4921 | 900.2409 | -0.3883 | 2.4573 |
| Tb927.9.9550 | 785.3595 | 672.5521 | 742.2423 | 600.4675 | 580.3178 | 704.4989 | 0.2231 | 0.6830 |
| Tb927.9.9580 | 322.5144 | 163.3341 | 235.6755 | 376.5846 | 350.9287 | 402.6940 | -0.6479 | 1.6808 |
| Tb927.9.9600 | 174.7979 | 100.8828 | 176.0794 | 65.2163 | 92.4902 | 68.1217 | 0.9961 | 2.0532 |
| Tb927.9.9610 | 189.5695 | 153.7262 | 135.4457 | 81.9181 | 95.4953 | 93.5595 | 0.8227 | 2.0631 |
| Tb927.9.9620 | 34.4672 | 57.6473 | 32.5070 | 19.4854 | 8.6814 | 22.4198 | 1.3093 | 1.1066 |
| Tb927.9.9640 | 263.4278 | 324.2662 | 414.4638 | 178.5496 | 138.2345 | 156.0762 | 1.0820 | 4.8523 |

| | | | | | | | | |
|---|---|---|---|---|---|---|---|---|
| Tb927.9.9670 | 347.1338 | 290.6386 | 243.8022 | 261.6607 | 261.7774 | 247.0489 | 0.1964 | 0.3405 |
| Tb927.9.9720 | 115.7113 | 180.1479 | 121.9011 | 175.3683 | 136.8989 | 143.5729 | -0.1228 | 0.1099 |
| Tb927.9.9730 | 147.7165 | 81.6670 | 124.6100 | 74.3625 | 102.5072 | 75.0201 | 0.4879 | 0.5777 |
| Tb927.9.9740 | 29.5433 | 122.5006 | 89.3941 | 9.1462 | 48.0816 | 31.0428 | 1.4494 | 1.1697 |
| Tb927.9.9820 | 91.0919 | 26.4217 | 73.1407 | 131.2280 | 67.7817 | 104.3383 | -0.6726 | 0.5766 |
| Tb927.9.9840 | 54.1627 | 48.0394 | 56.8872 | 90.2690 | 89.8190 | 53.8937 | -0.5595 | 0.5331 |
| Tb927.9.9860 | 83.7060 | 67.2552 | 89.3941 | 9.1462 | 11.6865 | 9.9164 | 2.9612 | 9.9051 |
| Tb927.9.9940 | 307.7428 | 357.8938 | 460.5153 | 517.7541 | 526.5600 | 413.9039 | -0.3760 | 0.9389 |
| Tb927.9.9970 | 283.1233 | 410.7372 | 268.1824 | 254.5028 | 200.6738 | 221.6110 | 0.5102 | 1.2232 |
