## Supplementary material for "Forward genetic analysis of anti-trypanosomal nitroaromatic drugs reveals novel genes and pathways of survival": CPW2_Present: All ORFs analyzed after weeks of continuous TbIEL Passage

| GENE ID | CP_W1_R1_+ Dox | CP_W1_R2_+ Dox | CP_W1_R2_+ Dox | IEL_R1_2024 | IEL_R2_2024 | IEL_R3_2024 | Log2FC (CP/IEL) | -Log10 (Deseq_padj) |
| --- | --- | --- | --- | --- | --- | --- | --- | --- |
| Tb927.11.1130 | 56.4701 | 64.2504 | 95.2675 | 1.1029 | 2.1557 | 2.7781 | 5.1709 | 15.8106 |
| Tb927.10.14510 | 33.2177 | 38.0743 | 17.5493 | 0.7353 | 0.9239 | 1.9844 | 4.6269 | 6.2696 |
| Tb927.11.10520 | 23.2524 | 23.7964 | 72.7041 | 1.8382 | 1.8478 | 1.1906 | 4.6180 | 6.9306 |
| Tb927.3.3550 | 16.6089 | 28.5557 | 50.1408 | 1.4706 | 2.1557 | 0.3969 | 4.5467 | 5.6013 |
| Tb927.9.15940 | 3.3218 | 9.5186 | 10.0282 | 0.3676 | 0.3080 | 0.3969 | 4.4471 | 1.9956 |
| Tb927.7.6080 | 16.6089 | 4.7593 | 7.5211 | 0.3676 | 0.6159 | 0.3969 | 4.3387 | 2.2623 |
| Tb927.3.4510 | 242.4893 | 242.7238 | 438.7317 | 14.7059 | 17.8619 | 13.0968 | 4.3365 | 35.2135 |
| Tb927.11.100 | 13.2871 | 16.6575 | 42.6197 | 0.7353 | 0.3080 | 2.7781 | 4.2919 | 3.5241 |
| Tb927.10.10360 | 16.6089 | 2.3796 | 2.5070 | 0.3676 | 0.3080 | 0.3969 | 4.2809 | 1.5762 |
| Tb927.9.14280 | 3.3218 | 26.1761 | 12.5352 | 0.3676 | 0.3080 | 1.5875 | 4.2730 | 2.3996 |
| Tb927.9.6270 | 83.0443 | 102.3247 | 110.3097 | 6.2500 | 3.0796 | 6.3500 | 4.2593 | 18.2231 |
| Tb927.11.230 | 39.8612 | 21.4168 | 30.0845 | 2.2059 | 1.5398 | 1.1906 | 4.1947 | 6.4325 |
| Tb927.3.5610 | 36.5395 | 11.8982 | 25.0704 | 3.3088 | 0.3080 | 0.7937 | 4.0601 | 3.2287 |
| Tb927.9.4080 | 16.6089 | 2.3796 | 5.0141 | 0.7353 | 0.3080 | 0.3969 | 4.0252 | 1.6613 |
| Tb927.10.15680 | 9.9653 | 2.3796 | 5.0141 | 0.3676 | 0.3080 | 0.3969 | 3.9884 | 1.4286 |
| Tb927.10.13790 | 6.6435 | 40.4540 | 15.0422 | 0.3676 | 3.3876 | 0.7937 | 3.7613 | 2.3121 |
| Tb927.11.20100 | 109.6184 | 83.2876 | 80.2252 | 4.4118 | 5.8513 | 9.9218 | 3.7610 | 13.5621 |
| Tb927.10.16420 | 332.1771 | 183.2327 | 263.2390 | 16.1765 | 20.3256 | 21.8280 | 3.7316 | 29.7483 |
| Tb927.3.1520 | 9.9653 | 33.3150 | 37.6056 | 1.8382 | 3.0796 | 1.1906 | 3.7282 | 4.0307 |
| Tb927.5.3990 | 56.4701 | 85.6672 | 80.2252 | 8.8236 | 0.9239 | 7.9375 | 3.6693 | 5.3755 |
| Tb927.6.1200 | 192.6627 | 118.9822 | 95.2675 | 15.0736 | 8.6230 | 9.5250 | 3.6076 | 14.6973 |
| Tb927.11.18470 | 295.6376 | 261.7609 | 280.7883 | 16.9118 | 24.6371 | 27.3842 | 3.6024 | 38.4772 |
| Tb927.10.6370 | 53.1483 | 26.1761 | 80.2252 | 4.7794 | 4.0035 | 4.3656 | 3.6007 | 7.2033 |
| Tb927.6.3560 | 96.3314 | 23.7964 | 40.1126 | 7.7206 | 0.3080 | 5.5562 | 3.5600 | 2.9396 |
| Tb927.9.8320 | 6.6435 | 21.4168 | 2.5070 | 0.3676 | 1.8478 | 0.3969 | 3.5323 | 1.4733 |
| Tb927.9.8370 | 9.9653 | 21.4168 | 27.5774 | 0.7353 | 0.6159 | 3.9687 | 3.5088 | 2.3971 |
| Tb927.9.9230 | 109.6184 | 104.7044 | 162.9575 | 21.6913 | 7.6991 | 4.3656 | 3.4840 | 7.2934 |
| Tb927.3.3840 | 19.9306 | 16.6575 | 70.1971 | 4.7794 | 0.6159 | 4.3656 | 3.4712 | 2.8487 |
| Tb927.8.4820 | 13.2871 | 19.0372 | 5.0141 | 1.1029 | 1.8478 | 0.3969 | 3.4551 | 1.9907 |
| Tb927.11.15530 | 199.3062 | 204.6495 | 253.2109 | 15.4412 | 30.1804 | 14.2874 | 3.4474 | 18.7094 |
| Tb927.6.1000 | 182.6974 | 121.3619 | 203.0701 | 14.7059 | 14.4743 | 18.2562 | 3.4180 | 21.6570 |
| Tb927.5.3050 | 172.7321 | 133.2601 | 175.4927 | 4.0441 | 15.3982 | 25.7967 | 3.4134 | 7.5013 |
| Tb927.10.16400 | 53.1483 | 40.4540 | 22.5633 | 3.3088 | 2.4637 | 5.1593 | 3.4104 | 5.4291 |
| Tb927.11.19450 | 9.9653 | 9.5186 | 7.5211 | 0.3676 | 0.6159 | 1.5875 | 3.4096 | 1.7087 |
| Tb927.9.11490 | 627.8147 | 749.5881 | 967.7168 | 69.1179 | 79.1466 | 74.6121 | 3.3978 | 61.0089 |
| Tb927.11.12160 | 391.9690 | 387.8821 | 396.1121 | 37.5001 | 35.1078 | 41.2748 | 3.3713 | 64.5675 |
| Tb927.11.19130 | 43.1830 | 21.4168 | 45.1267 | 2.2059 | 5.2354 | 3.1750 | 3.3490 | 4.9551 |
| Tb927.9.11470 | 674.3195 | 718.6527 | 930.1113 | 67.6473 | 79.7625 | 82.5496 | 3.3388 | 66.4999 |
| Tb927.3.1470 | 6.6435 | 26.1761 | 25.0704 | 1.4706 | 3.0796 | 1.1906 | 3.3385 | 2.6770 |
| Tb927.4.420 | 26.5742 | 40.4540 | 55.1548 | 3.6765 | 6.4672 | 1.9844 | 3.3252 | 4.9217 |
| Tb927.3.2950 | 79.7225 | 26.1761 | 32.5915 | 3.3088 | 5.5433 | 4.7625 | 3.3203 | 5.2327 |
| Tb927.1.4910 | 83.0443 | 95.1858 | 137.8871 | 8.8236 | 8.6230 | 14.6843 | 3.3115 | 12.4925 |
| Tb927.11.14330 | 1601.0935 | 1589.6028 | 2233.7713 | 167.2800 | 206.0275 | 176.2116 | 3.3032 | 76.3250 |
| Tb927.11.7250 | 853.6951 | 632.9855 | 962.7028 | 59.5590 | 99.4722 | 91.6777 | 3.2863 | 37.1589 |
| Tb927.7.2350 | 73.0790 | 121.3619 | 15.0422 | 7.3530 | 6.1593 | 8.3343 | 3.2649 | 4.4141 |
| Tb927.9.8200 | 2325.2395 | 2163.0972 | 2958.3054 | 166.5447 | 310.4271 | 302.0204 | 3.2568 | 40.1702 |
| Tb927.10.14720 | 46.5048 | 52.3522 | 70.1971 | 11.3971 | 0.3080 | 6.3500 | 3.2369 | 2.6863 |
| Tb927.3.2470 | 5876.2125 | 5911.0378 | 7511.0872 | 505.1488 | 803.1684 | 740.9619 | 3.2352 | 67.0303 |
| Tb927.8.3730 | 3.3218 | 28.5557 | 52.6478 | 6.9853 | 0.9239 | 1.1906 | 3.2328 | 1.7732 |
| Tb927.8.520 | 122.9055 | 61.8708 | 85.2393 | 9.1912 | 6.1593 | 13.4937 | 3.2257 | 9.0400 |
| Tb927.9.9140 | 106.2967 | 23.7964 | 85.2393 | 4.7794 | 12.0106 | 6.3500 | 3.2005 | 4.7849 |
| Tb927.9.6460 | 156.1232 | 173.7141 | 218.1123 | 29.4119 | 18.7858 | 11.9062 | 3.1895 | 13.9520 |
| Tb927.6.960 | 156.1232 | 135.6398 | 195.5490 | 15.0736 | 16.6300 | 22.6218 | 3.1695 | 19.4463 |
| Tb927.11.3690 | 86.3660 | 85.6672 | 42.6197 | 13.6030 | 8.0070 | 2.3812 | 3.1546 | 4.6778 |
| Tb927.8.3290 | 6.6435 | 11.8982 | 25.0704 | 0.3676 | 3.6956 | 0.7937 | 3.1538 | 1.5730 |
| Tb927.11.3780 | 19.9306 | 35.6947 | 20.0563 | 2.9412 | 1.2319 | 4.7625 | 3.1095 | 3.0909 |
| Tb927.8.1250 | 69.7572 | 92.8061 | 67.6900 | 7.7206 | 9.5469 | 9.5250 | 3.1073 | 11.4007 |
| Tb927.11.8340 | 19.9306 | 33.3150 | 35.0985 | 2.5735 | 4.9274 | 2.7781 | 3.1036 | 4.1577 |
| Tb927.11.11600 | 56.4701 | 19.0372 | 50.1408 | 2.2059 | 0.6159 | 11.9062 | 3.0999 | 2.0575 |
| Tb927.10.3620 | 36.5395 | 64.2504 | 85.2393 | 6.2500 | 11.0867 | 4.3656 | 3.0985 | 5.8339 |
| Tb927.7.3500 | 312.2465 | 259.3813 | 398.6191 | 36.0295 | 40.9591 | 37.3061 | 3.0842 | 32.8888 |
| Tb927.4.3440 | 46.5048 | 57.1115 | 77.7182 | 1.4706 | 7.0832 | 13.0968 | 3.0741 | 3.6715 |
| Tb927.1.4870 | 63.1136 | 71.3893 | 110.3097 | 8.8236 | 8.6230 | 11.9062 | 3.0716 | 10.0510 |
| Tb927.2.4110 | 149.4797 | 88.0469 | 12.5352 | 2.9412 | 14.7822 | 11.9062 | 3.0677 | 2.7694 |
| Tb927.11.7310 | 30663.2660 | 30250.0452 | 43020.7797 | 3822.0719 | 4493.1854 | 4237.4132 | 3.0496 | 90.8179 |
| Tb927.7.4750 | 39034.1284 | 37902.9830 | 50850.2608 | 4718.7661 | 5508.5405 | 5438.7478 | 3.0281 | 113.1760 |
| Tb927.6.1010 | 122.9055 | 149.9176 | 225.6335 | 15.0736 | 17.8619 | 28.5749 | 3.0277 | 12.3868 |
| Tb927.4.2460 | 564.7010 | 554.4572 | 714.5060 | 59.9267 | 80.0705 | 86.5183 | 3.0183 | 43.2123 |
| Tb927.5.3340 | 70956.3455 | 73000.3648 | 97483.6829 | 8869.5156 | 10656.1480 | 10535.7880 | 3.0057 | 97.4647 |
| Tb927.4.4780 | 49.8266 | 69.0097 | 87.7463 | 10.6618 | 8.3150 | 7.1437 | 2.9925 | 8.6166 |
| Tb927.11.3180 | 5514.1395 | 4637.9278 | 6523.3140 | 611.3991 | 710.7794 | 775.0930 | 2.9911 | 85.0010 |
| Tb927.6.1020 | 169.4103 | 145.1583 | 170.4786 | 17.6471 | 18.1698 | 25.3999 | 2.9886 | 19.8593 |

| | | | | | | | | |
|---|---|---|---|---|---|---|---|---|
| Tb927.9.8760 | 29.8959 | 11.8982 | 17.5493 | 5.5147 | 1.5398 | 0.3969 | 2.9791 | 1.7372 |
| Tb927.7.1210 | 59.7919 | 19.0372 | 20.0563 | 5.1471 | 3.0796 | 4.3656 | 2.9513 | 3.3662 |
| Tb927.6.1130 | 199.3062 | 190.3716 | 165.4645 | 26.1030 | 19.7097 | 26.5905 | 2.9411 | 22.8018 |
| Tb927.5.3070 | 43.1830 | 9.5186 | 52.6478 | 8.4559 | 2.4637 | 2.7781 | 2.9393 | 2.4585 |
| Tb927.6.1030 | 136.1926 | 140.3990 | 160.4505 | 18.3824 | 14.7822 | 24.2093 | 2.9382 | 16.5268 |
| Tb927.10.9300 | 59.7919 | 88.0469 | 42.6197 | 10.6618 | 10.1628 | 3.9687 | 2.9375 | 5.4090 |
| Tb927.8.4840 | 215.9151 | 166.5751 | 250.7038 | 19.8530 | 23.4052 | 39.6873 | 2.9354 | 14.2150 |
| Tb927.6.5240 | 83.0443 | 83.2876 | 122.8449 | 14.3383 | 16.0141 | 7.5406 | 2.9278 | 8.9581 |
| Tb927.9.10690 | 159.4450 | 218.9273 | 308.3657 | 20.9560 | 30.4884 | 39.2904 | 2.9267 | 13.7224 |
| Tb927.6.980 | 96.3314 | 130.8805 | 198.0560 | 15.8089 | 18.1698 | 22.6218 | 2.9192 | 12.1114 |
| Tb927.3.5830 | 2285.3783 | 1689.5478 | 2534.6159 | 276.8392 | 307.6554 | 275.4299 | 2.9190 | 66.3859 |
| Tb927.9.6310 | 6.6435 | 4.7593 | 7.5211 | 0.7353 | 0.6159 | 1.1906 | 2.9049 | 1.1562 |
| Tb927.8.2070 | 59.7919 | 21.4168 | 20.0563 | 6.9853 | 0.9239 | 5.5562 | 2.9043 | 2.2831 |
| Tb927.11.20240 | 378.6819 | 95.1858 | 213.0983 | 49.2649 | 26.1769 | 17.0655 | 2.8862 | 5.8722 |
| Tb927.10.8100 | 33.2177 | 30.9354 | 112.8167 | 8.4559 | 6.4672 | 9.5250 | 2.8667 | 4.0412 |
| Tb927.8.7320 | 9.9653 | 14.2779 | 5.0141 | 0.7353 | 2.1557 | 1.1906 | 2.8290 | 1.4092 |
| Tb927.10.5860 | 1142.6891 | 1089.8773 | 1070.5054 | 116.1769 | 179.5426 | 169.8617 | 2.8253 | 48.1115 |
| Tb927.6.4400 | 43.1830 | 19.0372 | 40.1126 | 4.4118 | 8.3150 | 1.5875 | 2.8145 | 2.7171 |
| Tb927.8.4895 | 6.6435 | 66.6301 | 62.6760 | 4.4118 | 3.6956 | 11.5093 | 2.8144 | 2.2921 |
| Tb927.3.2600 | 3959.5508 | 3424.3089 | 4475.0636 | 472.4281 | 570.6561 | 651.2686 | 2.8072 | 71.6488 |
| Tb927.9.3340 | 3550.9730 | 3631.3380 | 4239.4020 | 484.9281 | 546.0190 | 624.6781 | 2.7872 | 97.8139 |
| Tb927.4.1170 | 1976.4536 | 1887.0584 | 2386.7006 | 250.0009 | 320.2819 | 336.5483 | 2.7853 | 66.0989 |
| Tb927.10.2880 | 132.8708 | 168.9548 | 213.0983 | 26.8383 | 28.0247 | 21.0343 | 2.7660 | 16.3353 |
| Tb927.11.11220 | 169.4103 | 149.9176 | 213.0983 | 36.0295 | 22.7893 | 20.6374 | 2.7453 | 13.5590 |
| Tb927.10.5340 | 6.6435 | 19.0372 | 30.0845 | 6.2500 | 0.6159 | 1.5875 | 2.7436 | 1.4051 |
| Tb927.11.16210 | 9.9653 | 73.7690 | 60.1689 | 12.1324 | 9.2389 | 0.3969 | 2.7301 | 1.5475 |
| Tb927.11.13280 | 1086.2190 | 840.0146 | 1198.3644 | 123.1622 | 123.1853 | 225.8207 | 2.7273 | 21.8017 |
| Tb927.6.4450 | 23.2524 | 26.1761 | 45.1267 | 3.3088 | 7.3911 | 3.5719 | 2.7239 | 3.2220 |
| Tb927.2.2240 | 136.1926 | 97.5654 | 155.4364 | 35.6619 | 18.4778 | 4.7625 | 2.7215 | 3.9252 |
| Tb927.7.2230 | 86.3660 | 92.8061 | 45.1267 | 21.3236 | 0.9239 | 11.9062 | 2.7187 | 2.1377 |
| Tb927.11.15375 | 73.0790 | 90.4265 | 147.9153 | 20.9560 | 10.1628 | 17.0655 | 2.7036 | 7.1113 |
| Tb927.9.2700 | 212.5933 | 199.8902 | 228.1405 | 24.6324 | 44.0388 | 29.3686 | 2.7026 | 16.1010 |
| Tb927.8.7700 | 36.5395 | 35.6947 | 35.0985 | 3.6765 | 6.4672 | 6.3500 | 2.6988 | 4.4126 |
| Tb927.6.1050 | 132.8708 | 104.7044 | 185.5208 | 19.4854 | 18.4778 | 27.7811 | 2.6904 | 11.1512 |
| Tb927.11.5360 | 136.1926 | 295.0760 | 155.4364 | 21.6913 | 39.1113 | 30.5592 | 2.6871 | 9.3107 |
| Tb927.10.12400 | 63.1136 | 42.8336 | 70.1971 | 11.7647 | 11.0867 | 4.3656 | 2.6840 | 4.7795 |
| Tb927.11.450 | 66.4354 | 35.6947 | 30.0845 | 7.7206 | 0.3080 | 12.6999 | 2.6747 | 1.6277 |
| Tb927.7.6540 | 36.5395 | 23.7964 | 25.0704 | 4.4118 | 5.2354 | 3.5719 | 2.6718 | 3.5889 |
| Tb927.9.4990 | 813.8338 | 542.5590 | 706.9848 | 105.8827 | 133.9641 | 83.3433 | 2.6693 | 26.2779 |
| Tb927.10.6710 | 19.9306 | 16.6575 | 40.1126 | 1.4706 | 7.3911 | 3.1750 | 2.6634 | 2.0520 |
| Tb927.7.2490 | 69.7572 | 69.0097 | 122.8449 | 13.2353 | 7.6991 | 21.0343 | 2.6514 | 5.4113 |
| Tb927.10.13530 | 23.2524 | 71.3893 | 17.5493 | 9.1912 | 3.3876 | 5.5562 | 2.6459 | 2.4640 |
| Tb927.11.4470 | 99.6531 | 28.5557 | 62.6760 | 5.5147 | 16.6300 | 7.9375 | 2.6457 | 3.4026 |
| Tb927.10.5790 | 73.0790 | 45.2133 | 35.0985 | 10.2942 | 5.8513 | 8.3343 | 2.6372 | 4.8342 |
| Tb927.9.10470 | 69.7572 | 19.0372 | 35.0985 | 7.3530 | 7.0832 | 5.1593 | 2.6342 | 3.4022 |
| Tb927.11.10580 | 156.1232 | 104.7044 | 135.3801 | 22.4265 | 15.7061 | 25.7967 | 2.6305 | 11.3551 |
| Tb927.10.4840 | 13.2871 | 14.2779 | 5.0141 | 1.8382 | 0.3080 | 3.1750 | 2.6286 | 1.1383 |
| Tb927.6.970 | 126.2273 | 88.0469 | 142.9012 | 16.5442 | 15.7061 | 25.7967 | 2.6233 | 9.5135 |
| Tb927.6.1060 | 116.2620 | 114.2230 | 152.9293 | 19.1177 | 11.7026 | 32.1467 | 2.6147 | 7.1243 |
| Tb927.10.13410 | 13.2871 | 4.7593 | 10.0282 | 0.3676 | 1.8478 | 2.3812 | 2.5919 | 1.1101 |
| Tb927.10.10200 | 179.3756 | 252.2424 | 230.6475 | 30.1472 | 47.7343 | 32.1467 | 2.5905 | 15.4157 |
| Tb927.8.6330 | 2069.4632 | 1884.6787 | 2429.3203 | 286.7657 | 376.0233 | 407.9855 | 2.5758 | 50.0202 |
| Tb927.2.3370 | 36.5395 | 35.6947 | 22.5633 | 9.1912 | 2.7717 | 3.9687 | 2.5742 | 2.6807 |
| Tb927.11.4430 | 53.1483 | 16.6575 | 10.0282 | 6.9853 | 1.5398 | 4.7625 | 2.5695 | 1.6914 |
| Tb927.9.11220 | 33.2177 | 28.5557 | 7.5211 | 4.4118 | 2.4637 | 4.7625 | 2.5682 | 2.0820 |
| Tb927.8.3930 | 2481.3628 | 2141.6804 | 2898.1364 | 358.8248 | 416.3665 | 496.8850 | 2.5640 | 51.2645 |
| Tb927.2.6100 | 3.3218 | 4.7593 | 2.5070 | 0.7353 | 0.3080 | 0.7937 | 2.5500 | 0.6516 |
| Tb927.10.15120 | 66.4354 | 42.8336 | 65.1830 | 6.6177 | 10.7787 | 12.3031 | 2.5480 | 5.4231 |
| Tb927.11.1760 | 79.7225 | 66.6301 | 82.7323 | 9.1912 | 23.4052 | 6.3500 | 2.5451 | 4.0472 |
| Tb927.5.1990 | 1581.1629 | 1439.6851 | 1704.7861 | 256.2509 | 261.7689 | 295.6704 | 2.5383 | 88.6780 |
| Tb927.11.8840 | 9.9653 | 2.3796 | 2.5070 | 1.4706 | 0.6159 | 0.3969 | 2.5307 | 0.7175 |
| Tb927.8.6810 | 43.1830 | 54.7318 | 57.6619 | 12.1324 | 6.7752 | 8.3343 | 2.5246 | 5.2433 |
| Tb927.6.1040 | 112.9402 | 83.2876 | 157.9434 | 17.2795 | 20.6335 | 23.8124 | 2.5213 | 9.1615 |
| Tb927.10.13690 | 43.1830 | 30.9354 | 17.5493 | 6.6177 | 4.6195 | 4.7625 | 2.5038 | 3.0691 |
| Tb927.10.10790 | 13.2871 | 14.2779 | 15.0422 | 2.9412 | 1.8478 | 2.7781 | 2.5037 | 1.8455 |
| Tb927.7.6070 | 16.6089 | 14.2779 | 5.0141 | 1.1029 | 2.7717 | 2.3812 | 2.5011 | 1.3624 |
| Tb927.6.1150 | 33.2177 | 71.3893 | 57.6619 | 6.9853 | 15.3982 | 6.3500 | 2.5000 | 3.6887 |
| Tb927.7.6060 | 73.0790 | 19.0372 | 7.5211 | 12.8677 | 4.3115 | 0.3969 | 2.4869 | 1.0807 |
| Tb927.2.100 | 9.9653 | 16.6575 | 7.5211 | 1.4706 | 1.5398 | 3.1750 | 2.4839 | 1.3830 |
| Tb927.11.8250 | 431.8302 | 292.6963 | 348.4783 | 55.8825 | 64.0564 | 71.4371 | 2.4814 | 24.1132 |
| Tb927.3.3650 | 46.5048 | 9.5186 | 2.5070 | 0.3676 | 2.1557 | 7.9375 | 2.4675 | 0.8769 |
| Tb927.1.2490 | 6.6435 | 4.7593 | 2.5070 | 1.1029 | 0.6159 | 0.7937 | 2.4528 | 0.7478 |
| Tb927.11.6860 | 13.2871 | 21.4168 | 22.5633 | 0.3676 | 5.5433 | 4.7625 | 2.4276 | 1.3101 |
| Tb927.8.7680 | 49.8266 | 30.9354 | 35.0985 | 6.2500 | 6.1593 | 9.1281 | 2.4190 | 3.8874 |

| | | | | | | | | |
|---|---|---|---|---|---|---|---|---|
| Tb927.3.4200 | 9.9653 | 30.9354 | 32.5915 | 0.3676 | 11.3946 | 1.9844 | 2.4170 | 1.0507 |
| Tb927.11.9020 | 6.6435 | 4.7593 | 2.5070 | 1.1029 | 0.3080 | 1.1906 | 2.4166 | 0.6973 |
| Tb927.11.16150 | 441.7955 | 556.8369 | 606.7033 | 83.4562 | 102.5518 | 118.6650 | 2.4020 | 26.6282 |
| Tb927.10.6530 | 156.1232 | 109.4637 | 203.0701 | 13.2353 | 45.5786 | 29.7655 | 2.3997 | 5.0131 |
| Tb927.9.7390 | 6.6435 | 14.2779 | 7.5211 | 2.2059 | 0.9239 | 2.3812 | 2.3975 | 1.1458 |
| Tb927.2.2390 | 132.8708 | 138.0194 | 198.0560 | 29.4119 | 30.4884 | 29.3686 | 2.3974 | 13.5054 |
| Tb927.9.9860 | 69.7572 | 30.9354 | 50.1408 | 8.4559 | 10.7787 | 9.1281 | 2.3913 | 4.3569 |
| Tb927.8.3490 | 976.6006 | 856.6721 | 1168.2799 | 170.2212 | 207.2593 | 196.8490 | 2.3852 | 42.9693 |
| Tb927.10.6260 | 66.4354 | 80.9079 | 15.0422 | 4.4118 | 15.3982 | 11.5093 | 2.3687 | 2.1623 |
| Tb927.4.450 | 29.8959 | 11.8982 | 7.5211 | 2.2059 | 4.3115 | 2.7781 | 2.3674 | 1.5064 |
| Tb927.9.1880 | 39.8612 | 40.4540 | 40.1126 | 5.8824 | 9.2389 | 8.3343 | 2.3575 | 4.1386 |
| Tb927.11.6170 | 9.9653 | 11.8982 | 47.6337 | 2.2059 | 6.4672 | 5.1593 | 2.3381 | 1.4844 |
| Tb927.10.9860 | 73.0790 | 57.1115 | 55.1548 | 17.6471 | 18.4778 | 0.7937 | 2.3213 | 1.6062 |
| Tb927.11.13530 | 69.7572 | 23.7964 | 7.5211 | 6.6177 | 10.4708 | 2.7781 | 2.3189 | 1.4704 |
| Tb927.10.8880 | 36.5395 | 23.7964 | 27.5774 | 3.6765 | 8.6230 | 5.1593 | 2.3124 | 2.5529 |
| Tb927.11.11930 | 16.6089 | 21.4168 | 15.0422 | 1.8382 | 3.0796 | 5.9531 | 2.2988 | 1.6474 |
| Tb927.5.2950 | 6.6435 | 19.0372 | 37.6056 | 2.2059 | 6.4672 | 4.3656 | 2.2931 | 1.4836 |
| Tb927.11.16330 | 16.6089 | 30.9354 | 20.0563 | 4.4118 | 8.0070 | 1.5875 | 2.2682 | 1.6062 |
| Tb927.11.630 | 59.7919 | 16.6575 | 52.6478 | 12.8677 | 11.3946 | 2.3812 | 2.2623 | 1.7794 |
| Tb927.7.530 | 69.7572 | 83.2876 | 70.1971 | 13.9706 | 20.0176 | 13.0968 | 2.2428 | 6.2336 |
| Tb927.3.4820 | 182.6974 | 104.7044 | 172.9857 | 29.4119 | 38.4954 | 30.9561 | 2.2097 | 9.1130 |
| Tb927.10.13390 | 46.5048 | 11.8982 | 27.5774 | 5.5147 | 3.3876 | 9.5250 | 2.2087 | 1.7595 |
| Tb927.9.1780 | 46.5048 | 40.4540 | 35.0985 | 2.5735 | 13.2424 | 10.7156 | 2.1943 | 2.0858 |
| Tb927.6.2030 | 89.6878 | 118.9822 | 35.0985 | 27.2060 | 15.7061 | 10.3187 | 2.1941 | 2.9309 |
| Tb927.8.2510 | 76.4007 | 47.5929 | 87.7463 | 16.9118 | 20.9415 | 8.3343 | 2.1871 | 3.7222 |
| Tb927.9.7170 | 43.1830 | 38.0743 | 2.5070 | 7.3530 | 7.3911 | 3.5719 | 2.1795 | 1.2618 |
| Tb927.11.17720 | 3.3218 | 9.5186 | 5.0141 | 2.5735 | 0.3080 | 1.1906 | 2.1665 | 0.6464 |
| Tb927.4.1990 | 1999.7060 | 2115.5043 | 2810.3901 | 455.5163 | 602.9923 | 492.5194 | 2.1592 | 33.4247 |
| Tb927.2.690 | 6.6435 | 19.0372 | 7.5211 | 2.9412 | 3.3876 | 1.1906 | 2.1542 | 1.0286 |
| Tb927.3.2750 | 3.3218 | 9.5186 | 7.5211 | 2.2059 | 0.9239 | 1.5875 | 2.1452 | 0.7999 |
| Tb927.9.17760 | 1212.4463 | 1011.3491 | 1687.2369 | 237.8685 | 339.6836 | 308.7672 | 2.1416 | 19.6671 |
| Tb927.11.16780 | 275.7070 | 321.2521 | 343.4643 | 64.3385 | 72.6794 | 78.5809 | 2.1300 | 21.9800 |
| Tb927.1.1720 | 53.1483 | 40.4540 | 47.6337 | 11.0294 | 10.7787 | 10.3187 | 2.1285 | 4.3302 |
| Tb927.11.2020 | 116.2620 | 228.4459 | 142.9012 | 50.3678 | 35.7237 | 26.5905 | 2.1201 | 6.1045 |
| Tb927.10.11590 | 23.2524 | 38.0743 | 10.0282 | 5.8824 | 4.3115 | 6.3500 | 2.1173 | 1.7340 |
| Tb927.10.14400 | 129.5491 | 145.1583 | 165.4645 | 20.9560 | 35.4158 | 45.6404 | 2.1133 | 6.6354 |
| Tb927.10.1870 | 39.8612 | 26.1761 | 2.5070 | 3.3088 | 7.3911 | 5.1593 | 2.0900 | 1.1319 |
| Tb927.1.3220 | 9.9653 | 52.3522 | 52.6478 | 8.0883 | 3.6956 | 15.8749 | 2.0778 | 1.4586 |
| Tb927.2.5130 | 49.8266 | 33.3150 | 10.0282 | 10.6618 | 2.4637 | 9.1281 | 2.0581 | 1.3510 |
| Tb927.10.4500 | 458.4044 | 326.0113 | 446.2528 | 85.6621 | 88.0775 | 121.4431 | 2.0581 | 15.4084 |
| Tb927.11.20300 | 152.8015 | 164.1955 | 243.1827 | 34.5589 | 57.8971 | 42.4654 | 2.0551 | 7.8946 |
| Tb927.4.3800 | 338.8206 | 383.1228 | 579.1259 | 94.8533 | 97.0085 | 123.4275 | 2.0495 | 13.2699 |
| Tb927.8.5480 | 13.2871 | 40.4540 | 27.5774 | 2.5735 | 12.9345 | 4.3656 | 2.0381 | 1.2935 |
| Tb927.3.930 | 6.6435 | 4.7593 | 2.5070 | 0.3676 | 2.1557 | 0.7937 | 2.0289 | 0.5325 |
| Tb927.3.4070 | 9.9653 | 2.3796 | 2.5070 | 2.5735 | 0.6159 | 0.3969 | 2.0056 | 0.4988 |
| Tb927.9.2350 | 6.6435 | 21.4168 | 10.0282 | 2.2059 | 4.6195 | 2.7781 | 2.0046 | 1.0571 |
| Tb927.5.4410 | 126.2273 | 145.1583 | 47.6337 | 36.0295 | 26.4848 | 17.0655 | 1.9998 | 3.2122 |
| Tb927.9.9620 | 16.6089 | 145.1583 | 22.5633 | 18.0148 | 8.0070 | 20.6374 | 1.9959 | 1.2958 |
| Tb927.10.930 | 136.1926 | 142.7787 | 102.7886 | 36.0295 | 29.5645 | 30.1623 | 1.9939 | 8.6450 |
| Tb927.3.1230 | 46.5048 | 76.1486 | 100.2815 | 29.7795 | 12.0106 | 14.6843 | 1.9920 | 2.9248 |
| Tb927.7.1280 | 345.4642 | 326.0113 | 461.2951 | 87.1327 | 121.9535 | 76.9934 | 1.9842 | 12.0249 |
| Tb927.3.440 | 19.9306 | 23.7964 | 12.5352 | 6.6177 | 2.1557 | 5.5562 | 1.9812 | 1.3355 |
| Tb927.11.5390 | 225.8804 | 187.9919 | 122.8449 | 30.5148 | 53.5856 | 51.9904 | 1.9732 | 6.1541 |
| Tb927.9.11510 | 106.2967 | 130.8805 | 72.7041 | 32.7207 | 18.1698 | 28.5749 | 1.9671 | 4.7587 |
| Tb927.11.2930 | 166.0885 | 390.2618 | 340.9572 | 100.7356 | 61.2847 | 70.2465 | 1.9573 | 6.2246 |
| Tb927.4.2265 | 587.9534 | 635.3652 | 376.0558 | 146.6917 | 109.9429 | 156.3680 | 1.9534 | 12.4429 |
| Tb927.3.4700 | 179.3756 | 197.5105 | 77.7182 | 28.6766 | 47.7343 | 40.8779 | 1.9508 | 4.4479 |
| Tb927.7.1260 | 338.8206 | 337.9096 | 446.2528 | 94.4856 | 109.3270 | 89.2964 | 1.9386 | 17.8793 |
| Tb927.11.9270 | 39.8612 | 178.4734 | 95.2675 | 4.0441 | 29.8724 | 49.2123 | 1.9219 | 1.3106 |
| Tb927.10.14880 | 6.6435 | 4.7593 | 10.0282 | 1.8382 | 1.5398 | 2.3812 | 1.9021 | 0.7435 |
| Tb927.9.16460 | 83.0443 | 61.8708 | 85.2393 | 27.5736 | 18.7858 | 15.4780 | 1.8915 | 4.1787 |
| Tb927.2.4710 | 19.9306 | 11.8982 | 22.5633 | 2.2059 | 3.3876 | 9.1281 | 1.8882 | 1.0846 |
| Tb927.9.16950 | 9.9653 | 16.6575 | 15.0422 | 3.6765 | 0.6159 | 7.1437 | 1.8876 | 0.7967 |
| Tb927.11.16400 | 43.1830 | 78.5283 | 62.6760 | 9.5589 | 16.6300 | 24.2093 | 1.8834 | 2.6990 |
| Tb927.11.18330 | 43.1830 | 61.8708 | 82.7323 | 20.5883 | 17.2459 | 13.4937 | 1.8814 | 3.5689 |
| Tb927.9.8400 | 205.9498 | 168.9548 | 140.3942 | 51.1031 | 55.1254 | 32.9405 | 1.8800 | 7.0161 |
| Tb927.10.13660 | 119.5837 | 109.4637 | 45.1267 | 30.1472 | 16.0141 | 28.1780 | 1.8795 | 3.0403 |
| Tb927.7.1320 | 166.0885 | 130.8805 | 142.9012 | 41.5443 | 41.8830 | 35.7186 | 1.8762 | 9.6381 |
| Tb927.11.3680 | 53.1483 | 33.3150 | 17.5493 | 5.1471 | 9.8548 | 13.0968 | 1.8725 | 1.6724 |
| Tb927.1.2420 | 531.4833 | 387.8821 | 508.9288 | 119.1181 | 176.4630 | 94.8527 | 1.8669 | 9.6448 |
| Tb927.4.2770 | 83.0443 | 123.7415 | 145.4082 | 44.4854 | 24.9450 | 28.1780 | 1.8610 | 4.6415 |
| Tb927.7.1240 | 279.0287 | 295.0760 | 313.3798 | 72.0591 | 91.1572 | 86.5183 | 1.8305 | 16.3185 |
| Tb927.10.8980 | 3.3218 | 33.3150 | 42.6197 | 5.8824 | 7.6991 | 9.1281 | 1.8284 | 1.1274 |
| Tb927.10.900 | 66.4354 | 73.7690 | 17.5493 | 8.4559 | 12.9345 | 23.4155 | 1.8142 | 1.5855 |

| | | | | | | | | |
|---|---|---|---|---|---|---|---|---|
| Tb927.1.4650 | 189.3409 | 214.1680 | 310.8728 | 65.0738 | 52.3538 | 86.9152 | 1.8122 | 7.0134 |
| Tb927.10.4690 | 391.9690 | 323.6317 | 170.4786 | 94.1180 | 57.5891 | 100.4089 | 1.8106 | 5.2143 |
| Tb927.2.2470 | 242.4893 | 276.0388 | 258.2250 | 63.2355 | 77.2988 | 81.7558 | 1.8079 | 13.9520 |
| Tb927.2.2200 | 152.8015 | 42.8336 | 147.9153 | 27.9413 | 30.1804 | 40.0842 | 1.7996 | 2.7347 |
| Tb927.11.10220 | 179.3756 | 192.7512 | 137.8871 | 52.2061 | 48.9662 | 45.2435 | 1.7987 | 9.4723 |
| Tb927.3.3020 | 16.6089 | 11.8982 | 25.0704 | 2.2059 | 7.6991 | 5.5562 | 1.7880 | 1.0641 |
| Tb927.4.4910 | 199.3062 | 209.4087 | 273.2672 | 52.5737 | 74.2192 | 72.2309 | 1.7795 | 9.1795 |
| Tb927.9.9740 | 126.2273 | 69.0097 | 85.2393 | 8.4559 | 44.3467 | 28.5749 | 1.7767 | 1.8599 |
| Tb927.9.1390 | 239.1675 | 218.9273 | 393.6050 | 83.8238 | 99.1642 | 67.4684 | 1.7666 | 7.0484 |
| Tb927.3.3580 | 126.2273 | 104.7044 | 105.2956 | 34.1913 | 23.0973 | 42.4654 | 1.7528 | 4.7989 |
| Tb927.4.3920 | 6.6435 | 21.4168 | 25.0704 | 0.7353 | 0.6159 | 14.6843 | 1.7472 | 0.5203 |
| Tb927.6.3340 | 53.1483 | 4.7593 | 40.1126 | 12.8677 | 10.4708 | 5.5562 | 1.7434 | 1.0189 |
| Tb927.1.345 | 136.1926 | 149.9176 | 263.2390 | 47.0590 | 75.4510 | 43.6560 | 1.7271 | 4.3555 |
| Tb927.1.4520 | 325.5335 | 190.3716 | 544.0273 | 89.7062 | 79.7625 | 151.6055 | 1.7241 | 3.7879 |
| Tb927.11.3020 | 182.6974 | 118.9822 | 80.2252 | 50.0002 | 31.7202 | 33.7342 | 1.7157 | 3.7579 |
| Tb927.9.15330 | 56.4701 | 147.5380 | 210.5912 | 32.3531 | 64.6723 | 29.7655 | 1.7151 | 2.2820 |
| Tb927.2.6130 | 697.5719 | 740.0695 | 722.0271 | 248.5303 | 175.8471 | 235.7426 | 1.7122 | 19.2537 |
| Tb927.3.1690 | 116.2620 | 261.7609 | 288.3094 | 95.2209 | 46.1945 | 63.8966 | 1.7064 | 3.5848 |
| Tb927.10.7690 | 46.5048 | 130.8805 | 85.2393 | 25.0001 | 25.5610 | 30.9561 | 1.7044 | 3.0573 |
| Tb927.1.1620 | 89.6878 | 57.1115 | 255.7179 | 56.6178 | 21.8654 | 45.6404 | 1.7014 | 1.7749 |
| Tb927.8.4340 | 106.2967 | 71.3893 | 120.3378 | 21.3236 | 28.3326 | 42.0685 | 1.6987 | 3.4631 |
| Tb927.3.340 | 26.5742 | 54.7318 | 25.0704 | 9.1912 | 16.6300 | 7.1437 | 1.6950 | 1.5307 |
| Tb927.10.6440 | 116.2620 | 116.6026 | 92.7604 | 42.6472 | 28.9486 | 28.9717 | 1.6936 | 5.0331 |
| Tb927.10.2840 | 3.3218 | 2.3796 | 7.5211 | 1.8382 | 1.8478 | 0.3969 | 1.6928 | 0.4162 |
| Tb927.2.6050 | 106.2967 | 128.5008 | 177.9997 | 37.1325 | 61.5927 | 29.3686 | 1.6895 | 3.7237 |
| Tb927.9.17670 | 102.9749 | 85.6672 | 17.5493 | 29.7795 | 14.4743 | 19.4468 | 1.6877 | 1.5074 |
| Tb927.11.14120 | 973.2788 | 947.0986 | 1283.6037 | 358.0895 | 339.9915 | 298.4485 | 1.6858 | 21.8518 |
| Tb927.5.4530 | 36.5395 | 161.8158 | 200.5631 | 40.8090 | 45.2706 | 41.2748 | 1.6575 | 2.1060 |
| Tb927.1.2600 | 554.7357 | 611.5687 | 576.6188 | 169.8535 | 202.9479 | 184.1491 | 1.6468 | 24.4226 |
| Tb927.10.7375 | 106.2967 | 123.7415 | 150.4223 | 36.7648 | 36.9556 | 48.8154 | 1.6428 | 5.7177 |
| Tb927.7.1100 | 192.6627 | 102.3247 | 203.0701 | 53.3090 | 46.1945 | 59.9278 | 1.6387 | 4.8857 |
| Tb927.9.2450 | 96.3314 | 111.8433 | 35.0985 | 27.9413 | 14.1663 | 36.9092 | 1.6231 | 1.7773 |
| Tb927.6.730 | 76.4007 | 76.1486 | 137.8871 | 44.1178 | 32.9521 | 17.4624 | 1.6218 | 2.4277 |
| Tb927.11.20060 | 36.5395 | 45.2133 | 20.0563 | 9.9265 | 15.0902 | 7.9375 | 1.6211 | 1.5702 |
| Tb927.11.12360 | 76.4007 | 116.6026 | 45.1267 | 34.1913 | 12.6265 | 31.7498 | 1.6054 | 1.8246 |
| Tb927.5.4730 | 126.2273 | 92.8061 | 160.4505 | 40.0737 | 37.5715 | 47.2279 | 1.6036 | 4.9419 |
| Tb927.1.305 | 122.9055 | 118.9822 | 273.2672 | 57.3531 | 74.5271 | 38.0998 | 1.6016 | 2.9141 |
| Tb927.1.5030 | 1109.4714 | 701.9952 | 629.2666 | 229.4125 | 265.1564 | 308.7672 | 1.5991 | 9.2790 |
| Tb927.11.11570 | 69.7572 | 7.1389 | 27.5774 | 6.9853 | 8.0070 | 19.0499 | 1.5978 | 0.8662 |
| Tb927.10.13580 | 9.9653 | 9.5186 | 2.5070 | 3.3088 | 1.5398 | 2.3812 | 1.5951 | 0.5506 |
| Tb927.8.3960 | 13.2871 | 30.9354 | 15.0422 | 7.7206 | 5.5433 | 6.7468 | 1.5877 | 1.1307 |
| Tb927.8.1945 | 129.5491 | 66.6301 | 203.0701 | 54.0443 | 55.1254 | 23.8124 | 1.5835 | 2.1224 |
| Tb927.7.1030 | 53.1483 | 140.3990 | 193.0420 | 24.2648 | 76.6829 | 29.3686 | 1.5733 | 1.5886 |
| Tb927.1.5250 | 39.8612 | 47.5929 | 45.1267 | 12.5000 | 11.0867 | 21.4311 | 1.5680 | 1.9845 |
| Tb927.10.13200 | 106.2967 | 176.0937 | 127.8590 | 49.2649 | 40.9591 | 50.4029 | 1.5560 | 5.1632 |
| Tb927.6.330 | 3.3218 | 7.1389 | 5.0141 | 2.9412 | 1.2319 | 1.1906 | 1.5528 | 0.4428 |
| Tb927.3.3820 | 328.8553 | 242.7238 | 416.1684 | 103.6768 | 112.7146 | 120.6494 | 1.5503 | 8.2441 |
| Tb927.9.3680 | 1833.6175 | 1334.9808 | 1160.7588 | 334.1923 | 506.5997 | 639.3624 | 1.5469 | 7.6084 |
| Tb927.7.1340 | 109.6184 | 114.2230 | 142.9012 | 44.8531 | 47.4264 | 33.7342 | 1.5424 | 5.0131 |
| Tb927.4.4380 | 9.9653 | 21.4168 | 32.5915 | 3.3088 | 14.7822 | 3.9687 | 1.5423 | 0.7540 |
| Tb927.7.5290 | 13.2871 | 9.5186 | 2.5070 | 3.6765 | 0.6159 | 4.3656 | 1.5372 | 0.4684 |
| Tb927.10.16050 | 79.7225 | 142.7787 | 15.0422 | 50.3678 | 11.3946 | 20.2405 | 1.5368 | 0.9238 |
| Tb927.11.18800 | 16.6089 | 28.5557 | 12.5352 | 9.1912 | 6.4672 | 4.3656 | 1.5347 | 0.9942 |
| Tb927.3.980 | 156.1232 | 45.2133 | 165.4645 | 42.2796 | 42.4989 | 41.6717 | 1.5293 | 2.2033 |
| Tb927.8.3700 | 122.9055 | 76.1486 | 130.3660 | 37.5001 | 48.6582 | 27.3842 | 1.5284 | 3.2311 |
| Tb927.9.3390 | 245.8110 | 359.3264 | 323.4080 | 109.5592 | 99.4722 | 115.8869 | 1.5236 | 10.2172 |
| Tb927.2.1820 | 43.1830 | 130.8805 | 112.8167 | 13.6030 | 44.3467 | 42.8623 | 1.5176 | 1.5045 |
| Tb927.10.11720 | 36.5395 | 80.9079 | 52.6478 | 11.7647 | 24.9450 | 23.8124 | 1.5026 | 1.7392 |
| Tb927.10.5450 | 109.6184 | 99.9451 | 55.1548 | 33.0883 | 48.0423 | 11.9062 | 1.5011 | 1.5445 |
| Tb927.10.7070 | 53.1483 | 26.1761 | 90.2534 | 17.6471 | 15.0902 | 27.3842 | 1.4980 | 1.5214 |
| Tb927.10.7660 | 96.3314 | 83.2876 | 52.6478 | 30.1472 | 25.8689 | 25.7967 | 1.4962 | 3.1163 |
| Tb927.8.130 | 3.3218 | 4.7593 | 2.5070 | 1.1029 | 1.8478 | 0.7937 | 1.4954 | 0.3438 |
| Tb927.4.1130 | 69.7572 | 47.5929 | 110.3097 | 17.6471 | 28.6406 | 34.5280 | 1.4952 | 2.0530 |
| Tb927.10.10720 | 249.1328 | 387.8821 | 418.6754 | 125.7357 | 93.9288 | 156.7648 | 1.4947 | 5.6311 |
| Tb927.10.15530 | 182.6974 | 95.1858 | 105.2956 | 47.7943 | 46.5025 | 40.4810 | 1.4915 | 3.8265 |
| Tb927.7.3750 | 26.5742 | 9.5186 | 5.0141 | 3.3088 | 6.1593 | 4.7625 | 1.4866 | 0.6716 |
| Tb927.11.12910 | 421.8649 | 287.9370 | 403.6332 | 111.7651 | 137.6596 | 146.8430 | 1.4860 | 8.8387 |
| Tb927.7.3645 | 36.5395 | 21.4168 | 25.0704 | 5.5147 | 23.0973 | 0.7937 | 1.4845 | 0.5704 |
| Tb927.3.1660 | 172.7321 | 252.2424 | 125.3519 | 65.8090 | 48.0423 | 84.5340 | 1.4765 | 3.4852 |
| Tb927.10.9030 | 26.5742 | 64.2504 | 67.6900 | 28.3089 | 10.7787 | 18.6530 | 1.4741 | 1.4229 |
| Tb927.10.14630 | 36.5395 | 4.7593 | 22.5633 | 5.1471 | 4.9274 | 12.6999 | 1.4674 | 0.7067 |
| Tb927.4.4320 | 89.6878 | 152.2973 | 52.6478 | 25.0001 | 48.6582 | 33.7342 | 1.4579 | 1.9235 |
| Tb927.9.14080 | 3129.1081 | 3255.3541 | 4076.4445 | 1200.0041 | 1260.1861 | 1354.1307 | 1.4565 | 27.8253 |
| Tb927.7.2730 | 730.7896 | 713.8935 | 569.0977 | 243.0155 | 224.8132 | 268.2862 | 1.4506 | 16.3215 |

| | | | | | | | | |
|---|---|---|---|---|---|---|---|---|
| Tb927.7.2290 | 195.9845 | 154.6769 | 218.1123 | 81.9856 | 79.1466 | 47.6248 | 1.4425 | 4.3256 |
| Tb927.10.10150 | 116.2620 | 118.9822 | 57.6619 | 35.2942 | 29.5645 | 42.8623 | 1.4404 | 2.7050 |
| Tb927.2.3920 | 79.7225 | 78.5283 | 195.5490 | 51.1031 | 52.0458 | 27.7811 | 1.4377 | 1.9458 |
| Tb927.4.5100 | 116.2620 | 45.2133 | 102.7886 | 22.7942 | 49.8901 | 24.2093 | 1.4357 | 1.6776 |
| Tb927.11.15430 | 3.3218 | 16.6575 | 7.5211 | 4.0441 | 5.8513 | 0.3969 | 1.4339 | 0.4064 |
| Tb927.1.4740 | 53.1483 | 109.4637 | 102.7886 | 41.1766 | 36.3397 | 21.8280 | 1.4283 | 2.2241 |
| Tb927.6.1580 | 9.9653 | 47.5929 | 37.6056 | 4.4118 | 17.8619 | 13.4937 | 1.4281 | 0.8150 |
| Tb927.9.8000 | 39.8612 | 145.1583 | 145.4082 | 54.4120 | 31.1043 | 38.8936 | 1.4224 | 1.7222 |
| Tb927.10.13490 | 166.0885 | 214.1680 | 218.1123 | 71.6914 | 70.8316 | 82.5496 | 1.4192 | 7.3211 |
| Tb927.4.2390 | 76.4007 | 90.4265 | 102.7886 | 22.7942 | 40.9591 | 38.0998 | 1.4084 | 2.7418 |
| Tb927.5.645 | 59.7919 | 140.3990 | 50.1408 | 43.7501 | 20.3256 | 30.9561 | 1.4074 | 1.5554 |
| Tb927.9.5390 | 69.7572 | 80.9079 | 85.2393 | 38.6031 | 19.0937 | 31.7498 | 1.4065 | 2.3790 |
| Tb927.10.14780 | 19.9306 | 16.6575 | 25.0704 | 10.6618 | 9.8548 | 2.7781 | 1.3990 | 0.7963 |
| Tb927.1.470 | 6.6435 | 14.2779 | 10.0282 | 4.7794 | 4.0035 | 3.1750 | 1.3923 | 0.6335 |
| Tb927.10.2790 | 501.5874 | 314.1131 | 298.3376 | 135.6622 | 138.2755 | 148.4305 | 1.3907 | 6.8144 |
| Tb927.11.16710 | 79.7225 | 157.0566 | 170.4786 | 66.5443 | 39.4193 | 50.7997 | 1.3894 | 2.7184 |
| Tb927.10.9430 | 176.0539 | 176.0937 | 185.5208 | 91.9121 | 51.1219 | 63.8966 | 1.3795 | 4.1853 |
| Tb927.10.3800 | 667.6759 | 287.9370 | 340.9572 | 179.4124 | 169.6878 | 147.2399 | 1.3778 | 3.9658 |
| Tb927.9.2250 | 16.6089 | 33.3150 | 7.5211 | 12.5000 | 6.1593 | 3.5719 | 1.3773 | 0.6540 |
| Tb927.11.14020 | 36.5395 | 9.5186 | 27.5774 | 8.8236 | 11.0867 | 7.9375 | 1.3763 | 0.9424 |
| Tb927.6.590 | 49.8266 | 107.0840 | 105.2956 | 36.3972 | 28.6406 | 37.3061 | 1.3746 | 2.4518 |
| Tb927.11.10820 | 43.1830 | 76.1486 | 17.5493 | 9.9265 | 25.5610 | 17.8593 | 1.3611 | 0.9931 |
| Tb927.11.13790 | 6.6435 | 7.1389 | 10.0282 | 6.9853 | 1.5398 | 0.7937 | 1.3604 | 0.3895 |
| Tb927.6.4580 | 338.8206 | 202.2698 | 353.4924 | 91.5444 | 101.6279 | 155.9711 | 1.3552 | 3.8400 |
| Tb927.10.15820 | 129.5491 | 154.6769 | 100.2815 | 51.1031 | 48.9662 | 50.4029 | 1.3549 | 4.4369 |
| Tb927.8.7220 | 59.7919 | 59.4911 | 105.2956 | 22.0589 | 32.9521 | 33.3373 | 1.3513 | 2.1444 |
| Tb927.8.2600 | 76.4007 | 187.9919 | 200.5631 | 43.7501 | 64.9803 | 75.4059 | 1.3468 | 2.2408 |
| Tb927.10.10280 | 16.6089 | 35.6947 | 22.5633 | 3.6765 | 12.6265 | 13.4937 | 1.3418 | 0.7931 |
| Tb927.5.1730 | 36.5395 | 14.2779 | 20.0563 | 9.5589 | 11.0867 | 6.7468 | 1.3406 | 0.9541 |
| Tb927.5.1010 | 119.5837 | 142.7787 | 288.3094 | 84.9268 | 71.7555 | 63.1028 | 1.3310 | 2.6624 |
| Tb927.4.2830 | 152.8015 | 209.4087 | 350.9854 | 117.2798 | 84.9979 | 82.5496 | 1.3305 | 3.1280 |
| Tb927.10.14840 | 9.9653 | 26.1761 | 22.5633 | 8.4559 | 7.3911 | 7.9375 | 1.3303 | 0.9054 |
| Tb927.11.8960 | 205.9498 | 345.0485 | 140.3942 | 85.6621 | 60.0529 | 131.3650 | 1.3231 | 2.1945 |
| Tb927.5.1600 | 169.4103 | 354.5671 | 167.9716 | 86.7650 | 105.9394 | 85.7246 | 1.3193 | 3.1030 |
| Tb927.8.840 | 421.8649 | 492.5865 | 576.6188 | 192.2801 | 202.3319 | 205.5802 | 1.3179 | 12.4038 |
| Tb927.6.1220 | 46.5048 | 190.3716 | 130.3660 | 31.2501 | 64.3643 | 52.7841 | 1.3174 | 1.4480 |
| Tb927.8.1530 | 96.3314 | 152.2973 | 115.3238 | 37.1325 | 40.0352 | 69.8497 | 1.3168 | 2.4466 |
| Tb927.9.5590 | 109.6184 | 52.3522 | 52.6478 | 32.3531 | 24.3291 | 28.9717 | 1.3062 | 1.8799 |
| Tb927.9.3470 | 209.2716 | 302.2149 | 180.5068 | 98.8974 | 107.4792 | 74.2153 | 1.3046 | 4.2011 |
| Tb927.3.2840 | 83.0443 | 88.0469 | 132.8730 | 45.2207 | 51.7378 | 26.5905 | 1.3007 | 2.1969 |
| Tb927.9.11840 | 16.6089 | 21.4168 | 15.0422 | 8.8236 | 4.9274 | 7.9375 | 1.3004 | 0.8272 |
| Tb927.10.5210 | 53.1483 | 85.6672 | 55.1548 | 25.3677 | 28.9486 | 25.0030 | 1.2992 | 2.2440 |
| Tb927.11.10560 | 192.6627 | 354.5671 | 285.8024 | 118.3828 | 93.0049 | 129.3806 | 1.2988 | 4.4409 |
| Tb927.7.1530 | 83.0443 | 47.5929 | 140.3942 | 27.5736 | 49.5821 | 33.3373 | 1.2927 | 1.5554 |
| Tb927.11.7707 | 126.2273 | 142.7787 | 80.2252 | 51.1031 | 45.8865 | 45.6404 | 1.2903 | 3.2489 |
| Tb927.4.2470 | 3.3218 | 14.2779 | 10.0282 | 4.0441 | 5.8513 | 1.5875 | 1.2894 | 0.4430 |
| Tb927.2.5830 | 382.0036 | 183.2327 | 185.5208 | 112.8680 | 100.7040 | 91.6777 | 1.2873 | 3.1989 |
| Tb927.1.2510 | 26.5742 | 9.5186 | 25.0704 | 10.2942 | 4.3115 | 10.3187 | 1.2850 | 0.7225 |
| Tb927.8.1380 | 36.5395 | 76.1486 | 32.5915 | 36.0295 | 12.6265 | 11.5093 | 1.2806 | 0.9145 |
| Tb927.4.2610 | 16.6089 | 107.0840 | 72.7041 | 33.8236 | 32.0282 | 15.8749 | 1.2790 | 0.9475 |
| Tb927.9.2600 | 26.5742 | 40.4540 | 25.0704 | 15.8089 | 4.3115 | 18.2562 | 1.2743 | 0.7914 |
| Tb927.5.4370 | 252.4546 | 216.5477 | 366.0276 | 147.4270 | 86.8457 | 111.5213 | 1.2740 | 3.6779 |
| Tb927.4.1220 | 222.5586 | 183.2327 | 112.8167 | 73.5297 | 69.9077 | 69.8497 | 1.2733 | 3.6779 |
| Tb927.11.16610 | 9.9653 | 2.3796 | 22.5633 | 0.7353 | 13.2424 | 0.3969 | 1.2716 | 0.2780 |
| Tb927.10.2930 | 56.4701 | 145.1583 | 105.2956 | 48.5296 | 40.3432 | 40.0842 | 1.2665 | 2.1480 |
| Tb927.10.10070 | 215.9151 | 199.8902 | 253.2109 | 98.8974 | 89.9253 | 89.6933 | 1.2650 | 7.0178 |
| Tb927.11.3490 | 83.0443 | 228.4459 | 75.2112 | 45.2207 | 46.5025 | 70.2465 | 1.2645 | 1.5175 |
| Tb927.3.4240 | 33.2177 | 16.6575 | 7.5211 | 2.9412 | 11.3946 | 9.1281 | 1.2629 | 0.5730 |
| Tb927.3.730 | 3863.2194 | 3122.0940 | 3301.7696 | 1493.0198 | 1410.4722 | 1392.6274 | 1.2579 | 29.1983 |
| Tb927.11.14640 | 39.8612 | 171.3344 | 80.2252 | 40.4413 | 49.2741 | 33.3373 | 1.2563 | 1.3179 |
| Tb927.10.4160 | 245.8110 | 80.9079 | 157.9434 | 61.3973 | 79.1466 | 60.7216 | 1.2554 | 2.0390 |
| Tb927.11.12230 | 26.5742 | 7.1389 | 7.5211 | 5.1471 | 3.3876 | 8.3343 | 1.2538 | 0.5238 |
| Tb927.8.4200 | 747.3984 | 837.6350 | 1027.8858 | 379.7807 | 321.5137 | 397.2699 | 1.2535 | 11.4171 |
| Tb927.3.1810 | 119.5837 | 138.0194 | 20.0563 | 56.2502 | 34.7999 | 25.3999 | 1.2506 | 0.9183 |
| Tb927.9.8650 | 411.8996 | 511.6236 | 353.4924 | 150.7358 | 181.6984 | 205.1833 | 1.2500 | 6.8139 |
| Tb927.9.5770 | 6.6435 | 9.5186 | 2.5070 | 1.8382 | 0.9239 | 5.1593 | 1.2495 | 0.3274 |
| Tb927.10.14830 | 13.2871 | 16.6575 | 25.0704 | 9.5589 | 7.0832 | 6.7468 | 1.2473 | 0.8093 |
| Tb927.4.2170 | 169.4103 | 71.3893 | 77.7182 | 37.8678 | 62.2086 | 32.9405 | 1.2430 | 1.5782 |
| Tb927.8.2310 | 275.7070 | 221.3070 | 371.0417 | 99.2650 | 136.4278 | 132.9525 | 1.2354 | 4.4266 |
| Tb927.10.14590 | 49.8266 | 42.8336 | 12.5352 | 13.9706 | 14.1663 | 16.2718 | 1.2311 | 0.9623 |
| Tb927.11.14820 | 73.0790 | 57.1115 | 142.9012 | 51.1031 | 33.5680 | 32.1467 | 1.2289 | 1.5891 |
| Tb927.4.1810 | 285.6723 | 375.9839 | 255.7179 | 114.3386 | 109.6350 | 169.0679 | 1.2265 | 4.2870 |
| Tb927.3.3500 | 202.6280 | 209.4087 | 361.0135 | 65.0738 | 126.8809 | 139.3024 | 1.2252 | 2.3307 |
| Tb927.11.7211 | 73.0790 | 57.1115 | 72.7041 | 44.4854 | 24.3291 | 17.8593 | 1.2236 | 1.4289 |

| | | | | | | | | |
|---|---|---|---|---|---|---|---|---|
| Tb927.7.5795 | 229.2022 | 49.9725 | 167.9716 | 63.9708 | 63.1325 | 63.8966 | 1.2176 | 1.4223 |
| Tb927.11.15930 | 33.2177 | 52.3522 | 115.3238 | 19.8530 | 17.5539 | 50.0060 | 1.2119 | 0.8996 |
| Tb927.4.550 | 192.6627 | 202.2698 | 142.9012 | 67.2796 | 73.6032 | 91.2808 | 1.2112 | 4.1197 |
| Tb927.10.3180 | 146.1579 | 228.4459 | 270.7602 | 78.3091 | 94.2368 | 108.7432 | 1.2072 | 3.5230 |
| Tb927.10.9720 | 710.8589 | 628.2262 | 616.7315 | 266.9127 | 274.0874 | 305.5922 | 1.2051 | 14.8853 |
| Tb927.7.690 | 86.3660 | 85.6672 | 200.5631 | 33.0883 | 70.2156 | 58.7372 | 1.2051 | 1.4817 |
| Tb927.8.2400 | 634.4582 | 580.6333 | 471.3232 | 237.8685 | 232.2044 | 263.9206 | 1.1969 | 10.4828 |
| Tb927.2.3910 | 295.6376 | 425.9564 | 418.6754 | 161.7653 | 129.3446 | 209.1521 | 1.1949 | 4.5340 |
| Tb927.4.4480 | 249.1328 | 264.1406 | 260.7320 | 139.7064 | 106.8633 | 93.6620 | 1.1869 | 5.1538 |
| Tb927.11.11450 | 106.2967 | 88.0469 | 132.8730 | 37.8678 | 69.2918 | 36.5123 | 1.1841 | 1.9000 |
| Tb927.10.5490 | 53.1483 | 35.6947 | 45.1267 | 20.9560 | 11.7026 | 26.1936 | 1.1828 | 1.1702 |
| Tb927.5.5670 | 33.2177 | 45.2133 | 52.6478 | 22.7942 | 20.0176 | 15.4780 | 1.1792 | 1.4101 |
| Tb927.2.5060 | 56.4701 | 128.5008 | 85.2393 | 41.9119 | 30.4884 | 48.4185 | 1.1769 | 1.7254 |
| Tb927.11.7580 | 49.8266 | 19.0372 | 67.6900 | 22.0589 | 22.1734 | 15.8749 | 1.1761 | 1.0170 |
| Tb927.10.14740 | 43.1830 | 42.8336 | 30.0845 | 19.1177 | 12.0106 | 20.2405 | 1.1760 | 1.2081 |
| Tb927.10.350 | 26.5742 | 19.0372 | 17.5493 | 12.5000 | 7.6991 | 7.5406 | 1.1742 | 0.7972 |
| Tb927.4.720 | 99.6531 | 183.2327 | 160.4505 | 51.4708 | 80.3784 | 65.8809 | 1.1741 | 2.5557 |
| Tb927.8.6310 | 109.6184 | 85.6672 | 135.3801 | 73.5297 | 48.6582 | 24.6061 | 1.1700 | 1.4215 |
| Tb927.3.5020 | 431.8302 | 659.1616 | 506.4218 | 250.3685 | 236.8238 | 226.2176 | 1.1686 | 7.6382 |
| Tb927.7.6950 | 49.8266 | 45.2133 | 20.0563 | 20.2207 | 10.4708 | 20.6374 | 1.1590 | 0.9369 |
| Tb927.11.720 | 770.6508 | 835.2553 | 844.8720 | 378.3101 | 361.8569 | 363.9326 | 1.1530 | 20.3708 |
| Tb927.3.4410 | 156.1232 | 47.5929 | 160.4505 | 43.0149 | 57.5891 | 62.7059 | 1.1497 | 1.3556 |
| Tb927.11.12430 | 255.7763 | 197.5105 | 275.7742 | 112.1327 | 129.9605 | 86.1214 | 1.1472 | 3.9901 |
| Tb927.1.280 | 3.3218 | 2.3796 | 2.5070 | 1.1029 | 0.6159 | 1.9844 | 1.1461 | 0.2118 |
| Tb927.11.10720 | 86.3660 | 154.6769 | 215.6053 | 81.2503 | 64.3643 | 62.3091 | 1.1457 | 2.1079 |
| Tb927.2.5030 | 411.8996 | 609.1891 | 962.7028 | 267.6480 | 313.5067 | 318.6890 | 1.1441 | 3.4298 |
| Tb927.10.10600 | 179.3756 | 180.8530 | 177.9997 | 76.1032 | 102.8598 | 64.2934 | 1.1432 | 3.4983 |
| Tb927.2.2380 | 172.7321 | 209.4087 | 225.6335 | 64.7061 | 127.1889 | 83.7402 | 1.1425 | 2.6400 |
| Tb927.11.210 | 202.6280 | 202.2698 | 155.4364 | 97.4268 | 66.5201 | 90.0902 | 1.1405 | 3.6292 |
| Tb927.8.3830 | 66.4354 | 54.7318 | 42.6197 | 30.1472 | 29.8724 | 13.8906 | 1.1374 | 1.1887 |
| Tb927.10.12710 | 102.9749 | 109.4637 | 40.1126 | 28.6766 | 42.4989 | 43.2592 | 1.1371 | 1.3593 |
| Tb927.11.12400 | 126.2273 | 78.5283 | 97.7745 | 40.0737 | 53.8936 | 42.4654 | 1.1352 | 2.3643 |
| Tb927.3.5030 | 455.0826 | 397.4007 | 441.2388 | 206.6184 | 180.4665 | 201.2146 | 1.1349 | 10.2015 |
| Tb927.11.10630 | 272.3852 | 264.1406 | 235.6616 | 93.3827 | 143.5109 | 115.0932 | 1.1303 | 4.4041 |
| Tb927.2.2950 | 116.2620 | 85.6672 | 72.7041 | 33.4560 | 58.5130 | 32.5436 | 1.1291 | 1.6663 |
| Tb927.10.13030 | 102.9749 | 92.8061 | 243.1827 | 50.3678 | 77.6068 | 73.8184 | 1.1253 | 1.5175 |
| Tb927.7.5690 | 3.3218 | 45.2133 | 55.1548 | 4.4118 | 32.9521 | 10.7156 | 1.1198 | 0.4062 |
| Tb927.11.7410 | 46.5048 | 2.3796 | 85.2393 | 20.9560 | 21.2495 | 19.4468 | 1.1182 | 0.4963 |
| Tb927.8.4510 | 544.7704 | 321.2521 | 253.2109 | 188.6036 | 172.4595 | 152.0024 | 1.1173 | 3.0569 |
| Tb927.8.7980 | 312.2465 | 323.6317 | 376.0558 | 182.7212 | 195.5567 | 88.5027 | 1.1161 | 2.5960 |
| Tb927.4.960 | 176.0539 | 142.7787 | 195.5490 | 70.2208 | 89.9253 | 76.9934 | 1.1136 | 3.8118 |
| Tb927.8.3550 | 986.5659 | 1099.3959 | 1005.3224 | 459.9280 | 449.6265 | 521.4911 | 1.1134 | 16.7443 |
| Tb927.10.7130 | 152.8015 | 116.6026 | 170.4786 | 72.0591 | 78.8386 | 51.9904 | 1.1118 | 2.7407 |
| Tb927.3.3160 | 86.3660 | 102.3247 | 220.6194 | 67.2796 | 64.3643 | 58.7372 | 1.1116 | 1.7164 |
| Tb927.4.1450 | 305.6029 | 304.5945 | 378.5628 | 166.9123 | 164.7604 | 126.2056 | 1.1116 | 5.5885 |
| Tb927.6.4230 | 9.9653 | 66.6301 | 12.5352 | 20.5883 | 11.3946 | 9.9218 | 1.1092 | 0.5107 |
| Tb927.9.1950 | 378.6819 | 387.8821 | 345.9713 | 144.1181 | 196.1727 | 175.8147 | 1.1068 | 6.5460 |
| Tb927.3.2220 | 83.0443 | 61.8708 | 100.2815 | 48.8972 | 25.8689 | 39.2904 | 1.1045 | 1.5709 |
| Tb927.8.2890 | 431.8302 | 321.2521 | 235.6616 | 156.6182 | 131.8083 | 170.2585 | 1.1018 | 3.7340 |
| Tb927.8.3240 | 126.2273 | 49.9725 | 47.6337 | 26.1030 | 30.4884 | 46.4341 | 1.1016 | 1.0870 |
| Tb927.6.1230 | 33.2177 | 26.1761 | 30.0845 | 7.3530 | 31.4123 | 2.7781 | 1.0981 | 0.4501 |
| Tb927.11.10340 | 43.1830 | 59.4911 | 60.1689 | 29.7795 | 27.7167 | 19.0499 | 1.0969 | 1.4392 |
| Tb927.11.8020 | 56.4701 | 28.5557 | 5.0141 | 9.1912 | 12.9345 | 19.4468 | 1.0938 | 0.5206 |
| Tb927.11.4350 | 382.0036 | 161.8158 | 193.0420 | 111.0298 | 136.7357 | 94.8527 | 1.0937 | 2.0486 |
| Tb927.11.13590 | 76.4007 | 47.5929 | 248.1968 | 47.4266 | 60.3608 | 67.4684 | 1.0903 | 0.9025 |
| Tb927.11.7200 | 172.7321 | 61.8708 | 75.2112 | 57.3531 | 47.1184 | 39.2904 | 1.0897 | 1.3170 |
| Tb927.6.2450 | 6.6435 | 4.7593 | 27.5774 | 5.5147 | 8.6230 | 4.3656 | 1.0851 | 0.3986 |
| Tb927.11.2570 | 23.2524 | 38.0743 | 15.0422 | 15.8089 | 10.4708 | 9.9218 | 1.0848 | 0.7387 |
| Tb927.5.2900 | 239.1675 | 245.1034 | 260.7320 | 115.4416 | 108.0951 | 128.5869 | 1.0840 | 6.0592 |
| Tb927.5.1930 | 106.2967 | 61.8708 | 25.0704 | 29.4119 | 32.6441 | 28.1780 | 1.0801 | 0.9862 |
| Tb927.7.4410 | 298.9594 | 171.3344 | 190.5349 | 121.3239 | 109.0190 | 80.5652 | 1.0773 | 2.6624 |
| Tb927.10.5800 | 149.4797 | 138.0194 | 20.0563 | 61.7649 | 40.3432 | 43.2592 | 1.0761 | 0.7747 |
| Tb927.9.5040 | 295.6376 | 218.9273 | 157.9434 | 114.7063 | 77.9147 | 125.4119 | 1.0745 | 2.4321 |
| Tb927.4.1100 | 26.5742 | 78.5283 | 50.1408 | 27.9413 | 31.1043 | 15.4780 | 1.0736 | 0.9242 |
| Tb927.9.15240 | 36.5395 | 57.1115 | 87.7463 | 28.6766 | 35.4158 | 23.0186 | 1.0698 | 1.2168 |
| Tb927.1.750 | 23.2524 | 9.5186 | 7.5211 | 3.3088 | 2.1557 | 13.4937 | 1.0696 | 0.3488 |
| Tb927.5.4240 | 9.9653 | 33.3150 | 30.0845 | 16.1765 | 9.5469 | 9.9218 | 1.0685 | 0.6593 |
| Tb927.10.9025 | 9.9653 | 42.8336 | 25.0704 | 10.6618 | 17.5539 | 9.5250 | 1.0672 | 0.6261 |
| Tb927.8.6860 | 405.2560 | 592.5316 | 466.3092 | 211.3978 | 242.3672 | 249.2363 | 1.0640 | 6.3210 |
| Tb927.3.2040 | 13.2871 | 11.8982 | 35.0985 | 7.3530 | 4.3115 | 17.4624 | 1.0638 | 0.4604 |
| Tb927.10.2250 | 521.5180 | 392.6414 | 278.2813 | 178.3094 | 207.2593 | 182.1647 | 1.0636 | 3.8454 |
| Tb927.10.4030 | 49.8266 | 2.3796 | 110.3097 | 11.7647 | 34.1839 | 31.7498 | 1.0634 | 0.4110 |
| Tb927.1.2530 | 23.2524 | 7.1389 | 22.5633 | 9.9265 | 8.3150 | 6.7468 | 1.0632 | 0.5624 |
| Tb927.11.5670 | 229.2022 | 216.5477 | 75.2112 | 75.7356 | 63.4405 | 110.7276 | 1.0565 | 1.3176 |

| | | | | | | | | |
|---|---|---|---|---|---|---|---|---|
| Tb927.11.1550 | 33.2177 | 19.0372 | 20.0563 | 12.1324 | 16.6300 | 5.5562 | 1.0532 | 0.6149 |
| Tb927.10.14620 | 46.5048 | 28.5557 | 40.1126 | 18.0148 | 15.0902 | 22.2249 | 1.0482 | 1.0572 |
| Tb927.2.3340 | 19.9306 | 30.9354 | 37.6056 | 15.8089 | 18.1698 | 9.1281 | 1.0477 | 0.7840 |
| Tb927.8.6460 | 79.7225 | 178.4734 | 20.0563 | 42.2796 | 48.6582 | 44.0529 | 1.0473 | 0.7108 |
| Tb927.10.11990 | 156.1232 | 52.3522 | 40.1126 | 33.4560 | 30.4884 | 55.1653 | 1.0448 | 0.8385 |
| Tb927.10.5290 | 102.9749 | 73.7690 | 102.7886 | 43.7501 | 56.9732 | 34.1311 | 1.0434 | 1.7631 |
| Tb927.11.4060 | 587.9534 | 414.0582 | 363.5206 | 218.7507 | 224.5053 | 215.8989 | 1.0429 | 5.1455 |
| Tb927.11.4970 | 318.8900 | 261.7609 | 270.7602 | 136.0299 | 117.9500 | 158.7492 | 1.0412 | 4.8188 |
| Tb927.10.4490 | 122.9055 | 38.0743 | 117.8308 | 40.4413 | 48.9662 | 45.2435 | 1.0392 | 1.1582 |
| Tb927.3.700 | 132.8708 | 333.1503 | 190.5349 | 113.9710 | 99.7801 | 108.3463 | 1.0371 | 1.9844 |
| Tb927.1.1980 | 166.0885 | 49.9725 | 37.6056 | 29.4119 | 35.1078 | 57.9435 | 1.0342 | 0.7587 |
| Tb927.2.4445 | 102.9749 | 123.7415 | 100.2815 | 61.0296 | 44.3467 | 55.1653 | 1.0316 | 2.3870 |
| Tb927.11.1580 | 19.9306 | 26.1761 | 7.5211 | 9.5589 | 6.7752 | 9.9218 | 1.0316 | 0.5419 |
| Tb927.9.8815 | 308.9247 | 266.5202 | 461.2951 | 186.0300 | 155.2135 | 166.6867 | 1.0313 | 3.6210 |
| Tb927.6.3160 | 232.5240 | 109.4637 | 147.9153 | 64.7061 | 85.3058 | 88.1058 | 1.0280 | 1.9713 |
| Tb927.10.15670 | 249.1328 | 233.2052 | 335.9432 | 152.9417 | 130.2685 | 119.0619 | 1.0263 | 3.9901 |
| Tb927.8.2020 | 176.0539 | 126.1212 | 120.3378 | 69.8532 | 44.9626 | 92.0745 | 1.0255 | 1.7209 |
| Tb927.2.3285 | 43.1830 | 16.6575 | 30.0845 | 22.0589 | 10.4708 | 11.1124 | 1.0247 | 0.6650 |
| Tb927.5.5240 | 23.2524 | 21.4168 | 35.0985 | 11.3971 | 14.1663 | 13.8906 | 1.0197 | 0.8132 |
| Tb927.3.2980 | 3305.1619 | 2803.2216 | 2780.3056 | 1384.9312 | 1488.0789 | 1504.9425 | 1.0197 | 20.3164 |
| Tb927.9.6150 | 252.4546 | 240.3441 | 295.8305 | 126.1034 | 129.9605 | 133.7462 | 1.0178 | 5.7065 |
| Tb927.3.5580 | 96.3314 | 73.7690 | 230.6475 | 50.0002 | 64.3643 | 84.5340 | 1.0147 | 1.1006 |
| Tb927.5.2680 | 504.9092 | 347.4281 | 471.3232 | 200.3683 | 240.8273 | 213.5177 | 1.0099 | 5.3395 |
| Tb927.3.2130 | 401.9343 | 218.9273 | 155.4364 | 106.2504 | 132.7322 | 145.2555 | 1.0054 | 1.7624 |
| Tb927.10.6680 | 391.9690 | 306.9742 | 228.1405 | 118.7504 | 170.9197 | 170.6554 | 1.0038 | 2.8821 |
| Tb927.3.4000 | 3.3218 | 97.5654 | 265.7461 | 71.6914 | 72.3714 | 39.2904 | 1.0021 | 0.2505 |
| Tb927.3.4040 | 109.6184 | 73.7690 | 122.8449 | 30.5148 | 62.8245 | 59.1341 | 1.0019 | 1.3252 |
| Tb927.1.990 | 126.2273 | 135.6398 | 152.9293 | 90.4415 | 66.5201 | 50.7997 | 0.9997 | 2.0479 |
| Tb927.8.8050 | 89.6878 | 176.0937 | 42.6197 | 52.9414 | 51.1219 | 50.7997 | 0.9987 | 0.9908 |
| Tb927.11.8410 | 43.1830 | 28.5557 | 2.5070 | 10.2942 | 16.0141 | 10.3187 | 0.9980 | 0.4211 |
| Tb927.11.6060 | 19.9306 | 64.2504 | 45.1267 | 16.9118 | 30.7963 | 17.8593 | 0.9969 | 0.7624 |
| Tb927.9.13770 | 23.2524 | 9.5186 | 12.5352 | 9.1912 | 7.0832 | 5.9531 | 0.9959 | 0.4944 |
| Tb927.8.6270 | 23.2524 | 97.5654 | 60.1689 | 29.4119 | 33.2600 | 29.3686 | 0.9955 | 0.8860 |
| Tb927.2.6150 | 43.1830 | 28.5557 | 17.5493 | 17.2795 | 14.1663 | 12.6999 | 0.9946 | 0.7624 |
| Tb927.9.12040 | 39.8612 | 54.7318 | 87.7463 | 23.8971 | 41.5751 | 26.5905 | 0.9944 | 1.0291 |
| Tb927.9.9640 | 292.3158 | 287.9370 | 288.3094 | 165.0741 | 127.4968 | 143.6680 | 0.9940 | 5.1841 |
| Tb927.10.5090 | 26.5742 | 23.7964 | 17.5493 | 13.2353 | 10.7787 | 9.9218 | 0.9921 | 0.7088 |
| Tb927.10.13130 | 116.2620 | 69.0097 | 62.6760 | 45.9560 | 35.7237 | 41.6717 | 0.9909 | 1.5193 |
| Tb927.5.2300 | 352.1077 | 421.1971 | 361.0135 | 178.3094 | 183.2382 | 211.1364 | 0.9902 | 6.3974 |
| Tb927.10.4280 | 69.7572 | 42.8336 | 30.0845 | 18.3824 | 24.3291 | 28.1780 | 0.9900 | 0.9623 |
| Tb927.7.2870 | 6.6435 | 4.7593 | 7.5211 | 4.0441 | 3.0796 | 2.3812 | 0.9867 | 0.2978 |
| Tb927.9.12150 | 129.5491 | 147.5380 | 42.6197 | 74.6326 | 46.5025 | 40.4810 | 0.9813 | 0.9389 |
| Tb927.10.12520 | 508.2309 | 247.4831 | 205.5772 | 162.8682 | 168.4560 | 152.7961 | 0.9803 | 1.8679 |
| Tb927.10.7060 | 232.5240 | 190.3716 | 140.3942 | 88.2356 | 121.0296 | 74.6121 | 0.9803 | 2.1314 |
| Tb927.8.5730 | 461.7261 | 504.4847 | 546.5344 | 196.3242 | 241.1353 | 331.3890 | 0.9786 | 3.7700 |
| Tb927.10.15930 | 6.6435 | 40.4540 | 37.6056 | 20.2207 | 11.7026 | 11.9062 | 0.9778 | 0.5316 |
| Tb927.7.2950 | 89.6878 | 199.8902 | 35.0985 | 43.3825 | 71.1395 | 50.7997 | 0.9774 | 0.7585 |
| Tb927.2.3990 | 53.1483 | 90.4265 | 65.1830 | 16.5442 | 44.0388 | 46.0373 | 0.9764 | 0.8785 |
| Tb927.2.3315 | 33.2177 | 23.7964 | 35.0985 | 21.3236 | 12.3185 | 13.0968 | 0.9744 | 0.7681 |
| Tb927.11.14230 | 514.8745 | 461.6511 | 549.0414 | 284.9274 | 234.0522 | 257.5706 | 0.9738 | 7.3838 |
| Tb927.11.15080 | 558.0575 | 335.5299 | 431.2106 | 294.4863 | 178.3108 | 201.6115 | 0.9697 | 2.6902 |
| Tb927.11.13830 | 169.4103 | 207.0291 | 107.8027 | 83.8238 | 89.6173 | 73.8184 | 0.9689 | 2.1350 |
| Tb927.11.15390 | 63.1136 | 71.3893 | 112.8167 | 41.9119 | 48.6582 | 36.5123 | 0.9674 | 1.4857 |
| Tb927.7.7475 | 122.9055 | 83.2876 | 25.0704 | 48.5296 | 26.4848 | 42.4654 | 0.9666 | 0.7454 |
| Tb927.11.14770 | 79.7225 | 121.3619 | 17.5493 | 39.3384 | 34.1839 | 38.4967 | 0.9654 | 0.6793 |
| Tb927.7.7100 | 13124.3163 | 13254.6218 | 12186.7139 | 6582.0078 | 6547.6089 | 6651.9886 | 0.9630 | 46.0453 |
| Tb927.11.1650 | 3.3218 | 7.1389 | 20.0563 | 7.3530 | 6.1593 | 2.3812 | 0.9629 | 0.3044 |
| Tb927.3.4050 | 69.7572 | 168.9548 | 115.3238 | 36.3972 | 88.0775 | 58.3403 | 0.9615 | 1.0334 |
| Tb927.11.12250 | 136.1926 | 88.0469 | 67.6900 | 60.6620 | 51.7378 | 36.1154 | 0.9609 | 1.3252 |
| Tb927.4.1660 | 116.2620 | 216.5477 | 195.5490 | 74.2650 | 102.2438 | 97.2339 | 0.9592 | 2.0801 |
| Tb927.1.890 | 66.4354 | 83.2876 | 157.9434 | 49.6325 | 52.9697 | 56.7528 | 0.9591 | 1.3604 |
| Tb927.10.8680 | 119.5837 | 161.8158 | 185.5208 | 88.2356 | 88.0775 | 65.0872 | 0.9591 | 2.3281 |
| Tb927.9.5620 | 863.6604 | 797.1810 | 752.1115 | 409.5602 | 363.0888 | 473.0726 | 0.9527 | 7.9635 |
| Tb927.4.5300 | 13.2871 | 11.8982 | 17.5493 | 8.0883 | 7.6991 | 6.3500 | 0.9497 | 0.4914 |
| Tb927.3.2440 | 26.5742 | 78.5283 | 77.7182 | 22.7942 | 43.4228 | 29.7655 | 0.9450 | 0.8155 |
| Tb927.9.6940 | 176.0539 | 135.6398 | 145.4082 | 79.4120 | 70.2156 | 86.9152 | 0.9439 | 2.8243 |
| Tb927.1.2430 | 9.9653 | 16.6575 | 32.5915 | 14.3383 | 7.3911 | 9.5250 | 0.9435 | 0.4875 |
| Tb927.2.3780 | 96.3314 | 149.9176 | 80.2252 | 55.8825 | 50.1980 | 64.6903 | 0.9425 | 1.6244 |
| Tb927.8.7570 | 279.0287 | 69.0097 | 205.5772 | 77.9414 | 106.5553 | 101.9964 | 0.9417 | 1.0331 |
| Tb927.11.14010 | 235.8457 | 114.2230 | 188.0279 | 101.1033 | 107.4792 | 69.8497 | 0.9403 | 1.6804 |
| Tb927.5.2380 | 39.8612 | 76.1486 | 120.3378 | 35.2942 | 50.5060 | 38.4967 | 0.9400 | 1.0072 |
| Tb927.11.6565 | 53.1483 | 33.3150 | 102.7886 | 34.5589 | 30.1804 | 34.1311 | 0.9397 | 0.9054 |
| Tb927.9.13310 | 13.2871 | 83.2876 | 15.0422 | 17.6471 | 21.8654 | 19.4468 | 0.9395 | 0.4618 |
| Tb927.7.900 | 66.4354 | 57.1115 | 45.1267 | 27.2060 | 22.7893 | 37.7029 | 0.9388 | 1.1036 |

| | | | | | | | | |
|---|---|---|---|---|---|---|---|---|
| Tb927.7.1710 | 119.5837 | 133.2601 | 85.2393 | 82.3532 | 45.5786 | 48.4185 | 0.9387 | 1.3779 |
| Tb927.1.2450 | 13.2871 | 23.7964 | 12.5352 | 11.7647 | 8.0070 | 6.3500 | 0.9385 | 0.4812 |
| Tb927.3.2230 | 49.8266 | 59.4911 | 10.0282 | 15.4412 | 28.0247 | 18.6530 | 0.9357 | 0.5416 |
| Tb927.2.3265 | 29.8959 | 9.5186 | 45.1267 | 20.2207 | 10.7787 | 13.0968 | 0.9344 | 0.5133 |
| Tb927.10.6450 | 441.7955 | 409.2989 | 441.2388 | 187.8683 | 232.2044 | 256.3800 | 0.9330 | 5.2084 |
| Tb927.11.11460 | 146.1579 | 218.9273 | 170.4786 | 77.5738 | 86.8457 | 117.8713 | 0.9319 | 2.1782 |
| Tb927.3.2670 | 9.9653 | 19.0372 | 60.1689 | 23.5295 | 11.0867 | 12.6999 | 0.9316 | 0.4480 |
| Tb927.5.1520 | 152.8015 | 471.1697 | 195.5490 | 131.9857 | 124.1092 | 175.8147 | 0.9308 | 1.2056 |
| Tb927.1.610 | 195.9845 | 314.1131 | 476.3373 | 145.5887 | 222.0416 | 152.3992 | 0.9284 | 1.6735 |
| Tb927.3.3570 | 96.3314 | 183.2327 | 142.9012 | 52.2061 | 93.0049 | 78.1840 | 0.9279 | 1.4689 |
| Tb927.7.5930 | 16.6089 | 11.8982 | 32.5915 | 19.1177 | 6.7752 | 6.3500 | 0.9272 | 0.4128 |
| Tb927.3.3870 | 53.1483 | 104.7044 | 60.1689 | 58.8237 | 31.4123 | 25.3999 | 0.9242 | 0.8589 |
| Tb927.1.1660 | 584.6317 | 540.1794 | 576.6188 | 274.2656 | 325.2093 | 296.4641 | 0.9231 | 8.2730 |
| Tb927.10.15420 | 73.0790 | 73.7690 | 95.2675 | 48.1619 | 39.7273 | 40.4810 | 0.9197 | 1.6574 |
| Tb927.9.12720 | 76.4007 | 145.1583 | 77.7182 | 74.6326 | 46.8104 | 38.0998 | 0.9156 | 1.0625 |
| Tb927.9.1400 | 232.5240 | 33.3150 | 62.6760 | 75.0003 | 57.5891 | 40.0842 | 0.9133 | 0.5692 |
| Tb927.10.1400 | 13.2871 | 23.7964 | 10.0282 | 7.7206 | 9.5469 | 7.9375 | 0.9132 | 0.4633 |
| Tb927.10.9420 | 259.0981 | 135.6398 | 303.3517 | 148.1623 | 101.6279 | 120.2525 | 0.9126 | 1.6568 |
| Tb927.6.380 | 53.1483 | 11.8982 | 27.5774 | 10.2942 | 17.8619 | 20.2405 | 0.9087 | 0.5135 |
| Tb927.11.6910 | 63.1136 | 97.5654 | 42.6197 | 33.4560 | 40.6512 | 34.9248 | 0.9034 | 1.0706 |
| Tb927.7.4570 | 29.8959 | 28.5557 | 5.0141 | 8.8236 | 10.1628 | 14.6843 | 0.9030 | 0.4217 |
| Tb927.8.5190 | 152.8015 | 211.7884 | 115.3238 | 95.9562 | 80.9944 | 80.5652 | 0.9016 | 1.9557 |
| Tb927.5.1920 | 9.9653 | 9.5186 | 10.0282 | 0.7353 | 4.0035 | 11.1124 | 0.9009 | 0.2409 |
| Tb927.10.3650 | 684.2848 | 756.7271 | 777.1819 | 375.7366 | 398.8125 | 416.7167 | 0.9001 | 10.4018 |
| Tb927.7.620 | 86.3660 | 4.7593 | 57.6619 | 25.0001 | 32.0282 | 21.8280 | 0.9000 | 0.4184 |
| Tb927.9.3880 | 33.2177 | 38.0743 | 87.7463 | 26.4707 | 36.6476 | 22.6218 | 0.8997 | 0.7568 |
| Tb927.7.3150 | 122.9055 | 145.1583 | 112.8167 | 64.3385 | 75.7590 | 64.2934 | 0.8994 | 2.3105 |
| Tb927.11.13440 | 3.3218 | 30.9354 | 42.6197 | 11.7647 | 4.3115 | 25.7967 | 0.8990 | 0.3139 |
| Tb927.9.9600 | 179.3756 | 95.1858 | 117.8308 | 60.2943 | 85.3058 | 62.7059 | 0.8988 | 1.5383 |
| Tb927.8.550 | 66.4354 | 183.2327 | 135.3801 | 46.6913 | 66.5201 | 95.2495 | 0.8969 | 0.9891 |
| Tb927.9.15980 | 136.1926 | 80.9079 | 67.6900 | 55.5149 | 52.3538 | 43.2592 | 0.8965 | 1.3278 |
| Tb927.4.4280 | 26.5742 | 49.9725 | 35.0985 | 25.7354 | 17.8619 | 17.0655 | 0.8961 | 0.7779 |
| Tb927.11.16870 | 292.3158 | 135.6398 | 466.3092 | 176.4712 | 140.4313 | 164.3054 | 0.8935 | 1.2122 |
| Tb927.3.2070 | 1335.3519 | 1149.3685 | 1534.3075 | 604.4138 | 711.0874 | 849.3083 | 0.8925 | 5.5410 |
| Tb927.7.2500 | 142.8361 | 88.0469 | 105.2956 | 65.4414 | 76.9908 | 37.3061 | 0.8924 | 1.1866 |
| Tb927.10.6300 | 501.5874 | 409.2989 | 340.9572 | 211.7654 | 208.7992 | 252.4112 | 0.8901 | 4.0650 |
| Tb927.10.7960 | 182.6974 | 230.8255 | 268.2531 | 124.2651 | 137.0437 | 108.7432 | 0.8878 | 2.9617 |
| Tb927.9.11830 | 305.6029 | 385.5025 | 421.1825 | 200.7360 | 211.8788 | 191.2928 | 0.8875 | 4.8351 |
| Tb927.9.6010 | 126.2273 | 197.5105 | 97.7745 | 65.0738 | 68.6758 | 95.2495 | 0.8859 | 1.4137 |
| Tb927.11.8720 | 930.0958 | 730.5510 | 942.6465 | 424.2662 | 486.2741 | 496.8850 | 0.8848 | 6.9388 |
| Tb927.11.14760 | 56.4701 | 104.7044 | 127.8590 | 30.8825 | 77.2988 | 49.2123 | 0.8847 | 0.8617 |
| Tb927.3.5490 | 1611.0588 | 1444.4444 | 1564.3920 | 817.2822 | 821.9542 | 862.0082 | 0.8835 | 17.4417 |
| Tb927.8.3521 | 43.1830 | 45.2133 | 7.5211 | 17.2795 | 25.2530 | 9.1281 | 0.8823 | 0.4211 |
| Tb927.11.15220 | 146.1579 | 40.4540 | 57.6619 | 45.9560 | 25.8689 | 59.5310 | 0.8795 | 0.6515 |
| Tb927.5.1460 | 102.9749 | 133.2601 | 117.8308 | 62.1326 | 68.9838 | 62.3091 | 0.8789 | 2.2088 |
| Tb927.4.4220 | 282.3505 | 235.5848 | 245.6898 | 141.5446 | 145.0507 | 126.9994 | 0.8782 | 4.1388 |
| Tb927.9.6250 | 345.4642 | 157.0566 | 293.3235 | 153.6770 | 125.0331 | 152.7961 | 0.8760 | 1.7840 |
| Tb927.10.4750 | 611.2058 | 737.6899 | 744.5904 | 333.4570 | 348.6145 | 462.3571 | 0.8747 | 4.6811 |
| Tb927.7.2550 | 36.5395 | 78.5283 | 30.0845 | 15.0736 | 32.9521 | 31.7498 | 0.8731 | 0.6228 |
| Tb927.9.9730 | 126.2273 | 80.9079 | 218.1123 | 68.7502 | 94.5448 | 69.0559 | 0.8719 | 1.1199 |
| Tb927.10.12500 | 36.5395 | 47.5929 | 57.6619 | 18.3824 | 36.0317 | 23.4155 | 0.8714 | 0.7993 |
| Tb927.11.930 | 345.4642 | 297.4556 | 298.3376 | 179.7800 | 154.5976 | 178.9897 | 0.8708 | 4.6415 |
| Tb927.6.4500 | 166.0885 | 278.4184 | 313.3798 | 131.9857 | 133.0402 | 153.5899 | 0.8664 | 2.2316 |
| Tb927.3.5210 | 212.5933 | 276.0388 | 295.8305 | 147.7946 | 115.4863 | 169.8617 | 0.8642 | 2.5879 |
| Tb927.11.11810 | 1215.7681 | 1061.3216 | 952.6746 | 616.9139 | 546.6350 | 608.0095 | 0.8634 | 8.5599 |
| Tb927.6.370 | 46.5048 | 21.4168 | 17.5493 | 14.7059 | 15.3982 | 15.8749 | 0.8633 | 0.5880 |
| Tb927.4.1520 | 166.0885 | 61.8708 | 75.2112 | 44.8531 | 84.6899 | 35.3217 | 0.8632 | 0.7360 |
| Tb927.11.4480 | 76.4007 | 114.2230 | 5.0141 | 28.3089 | 58.5130 | 20.6374 | 0.8624 | 0.3577 |
| Tb927.1.1080 | 79.7225 | 35.6947 | 97.7745 | 43.3825 | 32.6441 | 40.8779 | 0.8611 | 0.8913 |
| Tb927.10.11950 | 93.0096 | 66.6301 | 52.6478 | 21.3236 | 42.8069 | 51.9904 | 0.8610 | 0.8118 |
| Tb927.3.2170 | 491.6221 | 383.1228 | 325.9150 | 211.7654 | 246.3707 | 199.6271 | 0.8608 | 3.5514 |
| Tb927.8.1260 | 122.9055 | 104.7044 | 162.9575 | 68.3826 | 53.2777 | 94.0589 | 0.8592 | 1.3864 |
| Tb927.5.4200 | 9.9653 | 28.5557 | 15.0422 | 11.7647 | 7.6991 | 10.7156 | 0.8557 | 0.4353 |
| Tb927.7.4630 | 19.9306 | 21.4168 | 87.7463 | 26.1030 | 24.0211 | 21.8280 | 0.8549 | 0.5008 |
| Tb927.2.2550 | 112.9402 | 173.7141 | 27.5774 | 77.5738 | 44.3467 | 51.9904 | 0.8543 | 0.5969 |
| Tb927.10.5650 | 102.9749 | 80.9079 | 165.4645 | 53.6767 | 73.2953 | 66.6747 | 0.8526 | 1.2861 |
| Tb927.1.560 | 730.7896 | 383.1228 | 473.8303 | 335.2953 | 321.8217 | 219.0739 | 0.8518 | 2.0299 |
| Tb927.7.2970 | 269.0634 | 278.4184 | 366.0276 | 163.6035 | 174.6152 | 169.8617 | 0.8502 | 3.8761 |
| Tb927.8.6700 | 6.6435 | 16.6575 | 25.0704 | 4.0441 | 13.2424 | 9.9218 | 0.8501 | 0.3404 |
| Tb927.3.3120 | 518.1962 | 373.6042 | 428.7036 | 234.9273 | 242.6751 | 251.6175 | 0.8495 | 4.9283 |
| Tb927.10.10630 | 192.6627 | 321.2521 | 250.7038 | 121.6916 | 132.7322 | 172.6398 | 0.8487 | 2.1466 |
| Tb927.3.3810 | 734.1113 | 913.7836 | 661.8581 | 416.9132 | 448.0867 | 419.4948 | 0.8483 | 6.0530 |
| Tb927.7.2150 | 1043.0360 | 1094.6366 | 1045.4350 | 588.2373 | 581.1269 | 602.0564 | 0.8467 | 14.6976 |
| Tb927.11.15740 | 694.2501 | 690.0970 | 646.8159 | 398.8984 | 394.5011 | 336.5483 | 0.8447 | 7.5286 |

| | | | | | | | | |
|---|---|---|---|---|---|---|---|---|
| Tb927.9.14160 | 186.0192 | 230.8255 | 293.3235 | 115.0739 | 141.3552 | 141.2868 | 0.8433 | 2.5180 |
| Tb927.10.4010 | 182.6974 | 211.7884 | 67.6900 | 73.5297 | 86.8457 | 96.8370 | 0.8432 | 0.9993 |
| Tb927.11.14370 | 56.4701 | 38.0743 | 60.1689 | 34.5589 | 34.1839 | 17.0655 | 0.8426 | 0.7571 |
| Tb927.5.4130 | 212.5933 | 299.8353 | 250.7038 | 187.1330 | 108.4031 | 131.7618 | 0.8422 | 1.9119 |
| Tb927.8.7370 | 292.3158 | 278.4184 | 193.0420 | 143.7505 | 123.1853 | 158.3523 | 0.8414 | 2.5713 |
| Tb927.10.13480 | 129.5491 | 138.0194 | 135.3801 | 77.5738 | 72.0634 | 76.1996 | 0.8380 | 2.4586 |
| Tb927.11.800 | 56.4701 | 85.6672 | 80.2252 | 46.6913 | 44.0388 | 34.9248 | 0.8345 | 1.2272 |
| Tb927.9.10920 | 86.3660 | 38.0743 | 150.4223 | 51.8384 | 48.3502 | 53.9747 | 0.8336 | 0.7618 |
| Tb927.11.2970 | 468.3697 | 756.7271 | 962.7028 | 402.2073 | 442.5433 | 387.3481 | 0.8326 | 2.4757 |
| Tb927.4.5335 | 176.0539 | 273.6592 | 213.0983 | 131.9857 | 122.2615 | 120.6494 | 0.8315 | 2.6536 |
| Tb927.10.11040 | 750.7202 | 1063.7012 | 829.8297 | 496.6929 | 510.2953 | 483.7882 | 0.8308 | 5.7919 |
| Tb927.9.1520 | 378.6819 | 659.1616 | 441.2388 | 268.7509 | 267.9281 | 298.8454 | 0.8299 | 2.8303 |
| Tb927.8.6470 | 259.0981 | 347.4281 | 290.8165 | 223.5302 | 153.0578 | 130.1743 | 0.8280 | 2.0230 |
| Tb927.11.16790 | 1856.8699 | 1701.4461 | 2181.1234 | 1051.4742 | 1147.1635 | 1036.2354 | 0.8272 | 9.2953 |
| Tb927.5.1050 | 89.6878 | 59.4911 | 82.7323 | 31.2501 | 46.1945 | 52.7841 | 0.8249 | 1.0577 |
| Tb927.3.1140 | 39.8612 | 83.2876 | 25.0704 | 28.3089 | 31.4123 | 24.6061 | 0.8229 | 0.6375 |
| Tb927.3.1530 | 9.9653 | 19.0372 | 17.5493 | 9.1912 | 6.4672 | 11.1124 | 0.8226 | 0.4021 |
| Tb927.9.12070 | 56.4701 | 57.1115 | 17.5493 | 13.2353 | 23.4052 | 37.3061 | 0.8212 | 0.4884 |
| Tb927.4.5200 | 132.8708 | 102.3247 | 255.7179 | 95.2209 | 108.4031 | 74.6121 | 0.8210 | 1.0857 |
| Tb927.11.9510 | 607.8841 | 754.3474 | 626.7596 | 334.9276 | 412.9789 | 380.2043 | 0.8208 | 5.4467 |
| Tb927.11.16800 | 59.7919 | 52.3522 | 122.8449 | 62.8679 | 28.3326 | 42.4654 | 0.8199 | 0.7122 |
| Tb927.8.1280 | 1262.2729 | 1361.1568 | 1183.3221 | 755.5173 | 700.0007 | 702.4652 | 0.8195 | 11.8720 |
| Tb927.11.790 | 83.0443 | 26.1761 | 75.2112 | 23.8971 | 32.6441 | 47.2279 | 0.8184 | 0.6275 |
| Tb927.8.7830 | 79.7225 | 40.4540 | 42.6197 | 19.8530 | 31.7202 | 39.6873 | 0.8174 | 0.7067 |
| Tb927.10.1960 | 76.4007 | 85.6672 | 50.1408 | 26.8383 | 56.6653 | 36.9092 | 0.8136 | 0.8151 |
| Tb927.10.9560 | 1189.1939 | 1235.0357 | 1210.8996 | 729.7819 | 656.5779 | 685.0028 | 0.8125 | 12.8381 |
| Tb927.1.1650 | 3.3218 | 30.9354 | 35.0985 | 13.6030 | 11.7026 | 15.0812 | 0.8121 | 0.3710 |
| Tb927.8.7750 | 73.0790 | 4.7593 | 75.2112 | 18.3824 | 32.9521 | 35.3217 | 0.8112 | 0.3557 |
| Tb927.10.15020 | 199.3062 | 295.0760 | 273.2672 | 158.4564 | 155.2135 | 126.2056 | 0.8111 | 2.5757 |
| Tb927.1.2470 | 3.3218 | 19.0372 | 22.5633 | 13.2353 | 5.8513 | 7.1437 | 0.8099 | 0.3067 |
| Tb927.11.14240 | 368.7166 | 342.6689 | 403.6332 | 194.1183 | 215.5743 | 226.6145 | 0.8092 | 4.6604 |
| Tb927.5.5410 | 3.3218 | 4.7593 | 5.0141 | 1.8382 | 3.6956 | 1.9844 | 0.8086 | 0.1842 |
| Tb927.5.4230 | 19.9306 | 16.6575 | 25.0704 | 11.7647 | 10.7787 | 12.6999 | 0.8081 | 0.5100 |
| Tb927.8.3390 | 146.1579 | 59.4911 | 132.8730 | 55.8825 | 52.0458 | 84.5340 | 0.8066 | 0.9106 |
| Tb927.3.1430 | 6.6435 | 23.7964 | 2.5070 | 8.4559 | 7.0832 | 3.5719 | 0.8061 | 0.2391 |
| Tb927.11.10880 | 584.6317 | 575.8741 | 639.2948 | 286.0304 | 346.4588 | 397.6668 | 0.8058 | 4.4080 |
| Tb927.11.10600 | 418.5431 | 249.8627 | 223.1264 | 185.6624 | 159.8330 | 161.1304 | 0.8054 | 1.9154 |
| Tb927.8.1880 | 89.6878 | 88.0469 | 172.9857 | 44.8531 | 64.9803 | 91.6777 | 0.8047 | 0.8948 |
| Tb927.5.620 | 36.5395 | 45.2133 | 72.7041 | 21.3236 | 37.8795 | 29.7655 | 0.8044 | 0.7312 |
| Tb927.7.4480 | 69.7572 | 85.6672 | 135.3801 | 47.4266 | 60.6688 | 59.5310 | 0.8041 | 1.1662 |
| Tb927.11.2825 | 152.8015 | 76.1486 | 80.2252 | 73.8973 | 53.5856 | 47.6248 | 0.8040 | 0.9965 |
| Tb927.8.4160 | 192.6627 | 76.1486 | 117.8308 | 66.9120 | 76.6829 | 75.4059 | 0.8040 | 1.1101 |
| Tb927.4.520 | 215.9151 | 354.5671 | 200.5631 | 146.6917 | 130.2685 | 166.6867 | 0.8037 | 1.8321 |
| Tb927.7.700 | 195.9845 | 42.8336 | 80.2252 | 53.6767 | 70.2156 | 56.7528 | 0.8033 | 0.6428 |
| Tb927.11.15540 | 142.8361 | 195.1309 | 288.3094 | 113.9710 | 111.4827 | 135.7306 | 0.8028 | 1.6336 |
| Tb927.11.7290 | 395.2907 | 566.3555 | 433.7177 | 240.8096 | 281.1705 | 281.7798 | 0.8010 | 3.6779 |
| Tb927.11.14430 | 335.4988 | 361.7060 | 431.2106 | 239.3391 | 202.3319 | 208.3583 | 0.7998 | 3.9901 |
| Tb927.1.2985 | 53.1483 | 64.2504 | 125.3519 | 49.2649 | 45.5786 | 45.6404 | 0.7998 | 0.9318 |
| Tb927.6.3600 | 724.1460 | 640.1245 | 559.0696 | 379.4131 | 393.2692 | 329.0077 | 0.7994 | 5.2171 |
| Tb927.5.2410 | 93.0096 | 69.0097 | 147.9153 | 55.1472 | 60.3608 | 63.1028 | 0.7967 | 1.1358 |
| Tb927.2.4530 | 109.6184 | 121.3619 | 140.3942 | 80.8826 | 82.8421 | 50.4029 | 0.7966 | 1.3507 |
| Tb927.11.3080 | 162.7668 | 233.2052 | 303.3517 | 123.5298 | 149.3622 | 132.1587 | 0.7960 | 1.9080 |
| Tb927.8.6880 | 109.6184 | 230.8255 | 180.5068 | 75.7356 | 121.3376 | 105.1713 | 0.7950 | 1.2404 |
| Tb927.8.3480 | 202.6280 | 237.9645 | 235.6616 | 127.5740 | 146.8985 | 116.2838 | 0.7947 | 2.8394 |
| Tb927.11.5790 | 408.5778 | 430.7157 | 355.9995 | 222.0596 | 200.4841 | 267.4924 | 0.7933 | 3.5631 |
| Tb927.9.4940 | 338.8206 | 271.2795 | 315.8868 | 172.0594 | 186.9338 | 173.8304 | 0.7914 | 3.9889 |
| Tb927.10.3850 | 172.7321 | 199.8902 | 72.7041 | 91.1768 | 86.8457 | 78.9777 | 0.7904 | 1.0289 |
| Tb927.7.5820 | 122.9055 | 149.9176 | 225.6335 | 83.4562 | 105.9394 | 100.4089 | 0.7898 | 1.5525 |
| Tb927.2.3275 | 6.6435 | 7.1389 | 5.0141 | 5.5147 | 4.9274 | 0.3969 | 0.7868 | 0.1727 |
| Tb927.7.2630 | 1209.1246 | 1401.6108 | 1514.2512 | 821.3263 | 915.2671 | 661.1904 | 0.7840 | 4.9582 |
| Tb927.9.9150 | 418.5431 | 311.7335 | 162.9575 | 163.2359 | 194.0169 | 159.1461 | 0.7837 | 1.3213 |
| Tb927.9.10680 | 375.3601 | 385.5025 | 481.3514 | 271.6921 | 198.6364 | 253.2050 | 0.7830 | 3.0911 |
| Tb927.11.7090 | 66.4354 | 90.4265 | 32.5915 | 31.9854 | 44.3467 | 33.7342 | 0.7828 | 0.7291 |
| Tb927.5.3980 | 1053.0013 | 1239.7950 | 1037.9139 | 660.6640 | 599.2967 | 679.8435 | 0.7823 | 7.9093 |
| Tb927.10.12940 | 106.2967 | 102.3247 | 195.5490 | 84.1915 | 82.5342 | 69.0559 | 0.7823 | 1.2374 |
| Tb927.8.4480 | 49.8266 | 99.9451 | 60.1689 | 49.6325 | 24.9450 | 48.8154 | 0.7800 | 0.7168 |
| Tb927.3.3780 | 13.2871 | 33.3150 | 60.1689 | 23.8971 | 23.7132 | 15.4780 | 0.7784 | 0.4711 |
| Tb927.2.4090 | 421.8649 | 359.3264 | 406.1402 | 251.4714 | 218.3460 | 221.4551 | 0.7772 | 4.5152 |
| Tb927.10.6900 | 39.8612 | 57.1115 | 37.6056 | 31.6178 | 25.8689 | 21.4311 | 0.7770 | 0.7587 |
| Tb927.8.1240 | 146.1579 | 221.3070 | 348.4783 | 138.9711 | 161.3728 | 119.8557 | 0.7755 | 1.2863 |
| Tb927.11.1420 | 355.4295 | 235.5848 | 350.9854 | 201.4713 | 177.3869 | 169.8617 | 0.7742 | 2.5568 |
| Tb927.7.3690 | 398.6125 | 171.3344 | 233.1546 | 183.0889 | 169.3798 | 115.0932 | 0.7710 | 1.1678 |
| Tb927.9.8820 | 66.4354 | 11.8982 | 22.5633 | 17.2795 | 17.5539 | 23.0186 | 0.7697 | 0.3986 |
| Tb927.11.5060 | 398.6125 | 416.4378 | 335.9432 | 195.2213 | 236.5159 | 243.2832 | 0.7689 | 3.5640 |

| | | | | | | | | |
|---|---|---|---|---|---|---|---|---|
| Tb927.5.1960 | 176.0539 | 76.1486 | 92.7604 | 72.0591 | 56.6653 | 71.4371 | 0.7687 | 0.9842 |
| Tb927.10.13550 | 179.3756 | 85.6672 | 75.2112 | 76.8385 | 68.3679 | 52.3872 | 0.7670 | 0.8819 |
| Tb927.11.9530 | 106.2967 | 64.2504 | 122.8449 | 75.0003 | 47.7343 | 49.2123 | 0.7666 | 0.9537 |
| Tb927.10.11800 | 96.3314 | 80.9079 | 27.5774 | 22.0589 | 51.1219 | 46.4341 | 0.7665 | 0.5332 |
| Tb927.10.4680 | 478.3350 | 321.2521 | 433.7177 | 223.8978 | 265.1564 | 232.9645 | 0.7660 | 3.0531 |
| Tb927.3.880 | 16.6089 | 11.8982 | 15.0422 | 4.4118 | 15.3982 | 5.5562 | 0.7651 | 0.2898 |
| Tb927.10.7880 | 33.2177 | 54.7318 | 40.1126 | 20.9560 | 26.1769 | 28.9717 | 0.7644 | 0.7301 |
| Tb927.10.4140 | 232.5240 | 197.5105 | 230.6475 | 159.9270 | 131.1924 | 97.2339 | 0.7637 | 1.7948 |
| Tb927.7.6260 | 322.2118 | 257.0016 | 265.7461 | 175.0006 | 173.0754 | 147.2399 | 0.7632 | 3.0874 |
| Tb927.5.4250 | 23.2524 | 16.6575 | 15.0422 | 8.8236 | 13.2424 | 9.9218 | 0.7622 | 0.4163 |
| Tb927.10.5590 | 335.4988 | 421.1971 | 340.9572 | 193.7507 | 218.6540 | 236.9332 | 0.7616 | 3.4802 |
| Tb927.8.2750 | 312.2465 | 271.2795 | 300.8446 | 172.4271 | 194.0169 | 153.9867 | 0.7607 | 3.2150 |
| Tb927.9.13380 | 49.8266 | 85.6672 | 70.1971 | 49.6325 | 40.0352 | 32.9405 | 0.7593 | 0.9111 |
| Tb927.6.2720 | 182.6974 | 161.8158 | 82.7323 | 87.8679 | 94.8527 | 68.6590 | 0.7570 | 1.0885 |
| Tb927.6.410 | 242.4893 | 554.4572 | 325.9150 | 247.7950 | 186.0099 | 233.7582 | 0.7569 | 1.3854 |
| Tb927.4.3130 | 46.5048 | 78.5283 | 117.8308 | 41.1766 | 50.8140 | 53.1810 | 0.7568 | 0.8527 |
| Tb927.10.13330 | 1753.8950 | 1820.4283 | 1978.0533 | 1114.7097 | 1087.7266 | 1090.6070 | 0.7553 | 14.3605 |
| Tb927.9.8190 | 435.1520 | 449.7529 | 481.3514 | 264.3391 | 247.6025 | 299.6391 | 0.7540 | 4.6117 |
| Tb927.2.4840 | 129.5491 | 66.6301 | 65.1830 | 62.8679 | 50.5060 | 39.6873 | 0.7540 | 0.8468 |
| Tb927.10.9610 | 285.6723 | 306.9742 | 258.2250 | 187.5006 | 161.0648 | 156.3680 | 0.7532 | 3.1804 |
| Tb927.11.14170 | 212.5933 | 135.6398 | 137.8871 | 79.7797 | 80.0705 | 126.9994 | 0.7528 | 1.2122 |
| Tb927.11.8230 | 3.3218 | 11.8982 | 32.5915 | 10.6618 | 11.0867 | 7.1437 | 0.7526 | 0.2774 |
| Tb927.1.3130 | 245.8110 | 173.7141 | 145.4082 | 68.0149 | 145.6667 | 120.2525 | 0.7512 | 1.0289 |
| Tb927.7.5230 | 833.7645 | 685.3377 | 626.7596 | 444.4868 | 408.9753 | 417.5104 | 0.7505 | 5.2529 |
| Tb927.11.4900 | 215.9151 | 237.9645 | 208.0842 | 136.7652 | 111.1748 | 146.4461 | 0.7501 | 2.3953 |
| Tb927.8.5510 | 116.2620 | 21.4168 | 32.5915 | 24.2648 | 34.7999 | 40.4810 | 0.7501 | 0.4179 |
| Tb927.11.9160 | 408.5778 | 285.5574 | 446.2528 | 253.3097 | 206.6434 | 217.0895 | 0.7493 | 2.4743 |
| Tb927.6.3590 | 79.7225 | 26.1761 | 167.9716 | 47.0590 | 50.5060 | 65.4840 | 0.7487 | 0.4892 |
| Tb927.11.10170 | 46.5048 | 83.2876 | 102.7886 | 61.3973 | 59.4369 | 18.2562 | 0.7485 | 0.5214 |
| Tb927.1.2570 | 355.4295 | 406.9193 | 323.4080 | 242.6479 | 201.7160 | 202.8021 | 0.7482 | 3.3762 |
| Tb927.10.9350 | 591.2752 | 697.2359 | 932.6183 | 468.0163 | 444.3911 | 413.5417 | 0.7479 | 3.3549 |
| Tb927.3.4490 | 66.4354 | 111.8433 | 150.4223 | 39.3384 | 77.2988 | 80.5652 | 0.7463 | 0.7624 |
| Tb927.11.6540 | 627.8147 | 754.3474 | 634.2807 | 331.9864 | 401.8922 | 470.2945 | 0.7460 | 3.5380 |
| Tb927.5.1560 | 56.4701 | 54.7318 | 238.1687 | 72.4267 | 72.9873 | 63.8966 | 0.7449 | 0.5165 |
| Tb927.10.5750 | 245.8110 | 323.6317 | 255.7179 | 139.3387 | 182.3143 | 172.6398 | 0.7437 | 2.4097 |
| Tb927.5.4180 | 16.6089 | 23.7964 | 20.0563 | 12.1324 | 10.4708 | 13.8906 | 0.7422 | 0.4459 |
| Tb927.11.12570 | 275.7070 | 402.1600 | 243.1827 | 170.5888 | 226.6610 | 155.5742 | 0.7389 | 1.6743 |
| Tb927.11.1440 | 56.4701 | 69.0097 | 70.1971 | 45.9560 | 32.3362 | 39.6873 | 0.7387 | 0.9632 |
| Tb927.6.3200 | 388.6472 | 497.3458 | 456.2810 | 234.9273 | 317.8182 | 253.6019 | 0.7386 | 3.0092 |
| Tb927.11.7530 | 96.3314 | 147.5380 | 115.3238 | 77.5738 | 77.6068 | 61.5153 | 0.7381 | 1.3831 |
| Tb927.3.1550 | 6414.3394 | 5963.3900 | 5793.7658 | 3671.3361 | 3524.3326 | 3703.2221 | 0.7366 | 20.4562 |
| Tb927.8.4220 | 239.1675 | 235.5848 | 198.0560 | 146.6917 | 97.3164 | 159.9398 | 0.7360 | 1.6301 |
| Tb927.11.9190 | 66.4354 | 42.8336 | 45.1267 | 27.2060 | 32.3362 | 32.1467 | 0.7350 | 0.8094 |
| Tb927.11.7010 | 900.1999 | 782.9032 | 1025.3787 | 471.6928 | 560.4933 | 597.2939 | 0.7327 | 4.3479 |
| Tb927.8.7270 | 26.5742 | 19.0372 | 42.6197 | 15.0736 | 16.3221 | 21.8280 | 0.7324 | 0.4914 |
| Tb927.11.1750 | 355.4295 | 278.4184 | 215.6053 | 160.2947 | 173.0754 | 175.0210 | 0.7320 | 2.2187 |
| Tb927.3.4080 | 328.8553 | 211.7884 | 456.2810 | 191.5448 | 197.0965 | 211.9302 | 0.7303 | 1.5229 |
| Tb927.6.630 | 425.1867 | 195.1309 | 303.3517 | 230.1478 | 171.8436 | 152.7961 | 0.7278 | 1.2536 |
| Tb927.10.4310 | 232.5240 | 321.2521 | 253.2109 | 152.5741 | 164.4524 | 173.0366 | 0.7265 | 2.6279 |
| Tb927.7.7220 | 172.7321 | 259.3813 | 230.6475 | 111.7651 | 134.8879 | 156.7648 | 0.7248 | 1.7620 |
| Tb927.2.3440 | 265.7417 | 195.1309 | 348.4783 | 129.0446 | 182.3143 | 178.1960 | 0.7243 | 1.5152 |
| Tb927.11.4370 | 205.9498 | 233.2052 | 381.0698 | 191.9124 | 152.7498 | 153.9867 | 0.7234 | 1.5144 |
| Tb927.8.7090 | 554.7357 | 499.7254 | 541.5203 | 263.6038 | 365.2445 | 336.5483 | 0.7233 | 3.3733 |
| Tb927.11.14930 | 29.8959 | 40.4540 | 75.2112 | 28.3089 | 34.4919 | 26.1936 | 0.7225 | 0.6106 |
| Tb927.11.10150 | 1292.1688 | 1556.2877 | 1639.6031 | 883.4589 | 886.9345 | 957.2577 | 0.7218 | 7.2365 |
| Tb927.5.1530 | 245.8110 | 259.3813 | 250.7038 | 121.6916 | 185.3939 | 152.0024 | 0.7193 | 1.9923 |
| Tb927.8.5230 | 23.2524 | 138.0194 | 110.3097 | 64.7061 | 46.5025 | 55.5622 | 0.7190 | 0.5036 |
| Tb927.11.13850 | 93.0096 | 61.8708 | 183.0138 | 58.0884 | 57.5891 | 90.0902 | 0.7187 | 0.6774 |
| Tb927.7.5430 | 43.1830 | 73.7690 | 12.5352 | 23.8971 | 35.4158 | 19.4468 | 0.7186 | 0.3887 |
| Tb927.6.3660 | 43.1830 | 23.7964 | 52.6478 | 18.0148 | 32.0282 | 22.2249 | 0.7184 | 0.5272 |
| Tb927.11.6310 | 511.5527 | 380.7432 | 328.4220 | 204.0448 | 281.1705 | 253.6019 | 0.7177 | 2.1183 |
| Tb927.6.4640 | 63.1136 | 59.4911 | 127.8590 | 57.7208 | 43.4228 | 51.9904 | 0.7172 | 0.7840 |
| Tb927.8.1420 | 69.7572 | 152.2973 | 60.1689 | 49.2649 | 59.4369 | 64.2934 | 0.7164 | 0.7347 |
| Tb927.4.5060 | 232.5240 | 192.7512 | 290.8165 | 160.2947 | 125.0331 | 151.2086 | 0.7147 | 1.8984 |
| Tb927.5.1540 | 2464.7539 | 2113.1246 | 2484.4751 | 1383.8283 | 1572.1529 | 1347.3839 | 0.7133 | 8.0215 |
| Tb927.3.1410 | 176.0539 | 328.3910 | 200.5631 | 106.9857 | 180.1586 | 144.8587 | 0.7124 | 1.1427 |
| Tb927.7.5390 | 1826.9739 | 1782.3540 | 1865.2366 | 1044.1212 | 1201.6730 | 1098.9414 | 0.7104 | 10.5475 |
| Tb927.8.4040 | 6.6435 | 14.2779 | 7.5211 | 9.5589 | 2.1557 | 5.9531 | 0.7093 | 0.2095 |
| Tb927.8.2330 | 146.1579 | 187.9919 | 142.9012 | 118.3828 | 80.0705 | 94.4558 | 0.7088 | 1.4368 |
| Tb927.6.4000 | 73.0790 | 118.9822 | 135.3801 | 62.8679 | 69.5997 | 69.8497 | 0.7088 | 1.1617 |
| Tb927.9.11130 | 946.7047 | 1006.5898 | 1220.9277 | 641.5463 | 654.1142 | 654.8405 | 0.7052 | 6.0882 |
| Tb927.4.630 | 189.3409 | 52.3522 | 155.4364 | 65.0738 | 101.0120 | 75.8027 | 0.7049 | 0.6378 |
| Tb927.6.2040 | 259.0981 | 92.8061 | 280.7883 | 155.8829 | 98.2403 | 132.9525 | 0.7047 | 0.7695 |
| Tb927.9.9970 | 169.4103 | 423.5768 | 418.6754 | 235.2949 | 185.0860 | 203.9927 | 0.7040 | 1.0838 |

| | | | | | | | | |
|---|---|---|---|---|---|---|---|---|
| Tb927.9.12610 | 19.9306 | 14.2779 | 30.0845 | 16.9118 | 5.2354 | 17.4624 | 0.7038 | 0.3088 |
| Tb927.11.16970 | 142.8361 | 207.0291 | 102.7886 | 83.8238 | 109.3270 | 85.3277 | 0.7033 | 1.0939 |
| Tb927.11.11110 | 581.3099 | 435.4750 | 431.2106 | 259.1921 | 303.0359 | 323.4515 | 0.7029 | 2.9396 |
| Tb927.5.4170 | 26.5742 | 21.4168 | 5.0141 | 14.3383 | 9.8548 | 7.9375 | 0.7023 | 0.2894 |
| Tb927.3.4750 | 680.9630 | 721.0324 | 649.3230 | 392.6484 | 401.8922 | 467.5164 | 0.7018 | 5.1567 |
| Tb927.6.2410 | 109.6184 | 61.8708 | 85.2393 | 62.5002 | 50.1980 | 43.6560 | 0.7016 | 0.9118 |
| Tb927.11.14300 | 86.3660 | 49.9725 | 100.2815 | 55.8825 | 26.4848 | 63.1028 | 0.7000 | 0.5931 |
| Tb927.11.9790 | 99.6531 | 49.9725 | 190.5349 | 65.0738 | 82.8421 | 61.9122 | 0.6969 | 0.6043 |
| Tb927.10.8940 | 279.0287 | 121.3619 | 230.6475 | 136.3975 | 112.0987 | 138.5087 | 0.6968 | 1.0984 |
| Tb927.8.4670 | 39.8612 | 11.8982 | 65.1830 | 26.8383 | 16.6300 | 28.5749 | 0.6965 | 0.3726 |
| Tb927.10.4670 | 232.5240 | 61.8708 | 62.6760 | 78.6767 | 70.8316 | 68.6590 | 0.6942 | 0.5203 |
| Tb927.3.3300 | 382.0036 | 414.0582 | 453.7740 | 209.9272 | 310.7350 | 252.8081 | 0.6937 | 2.3888 |
| Tb927.10.2360 | 421.8649 | 257.0016 | 368.5347 | 242.6479 | 194.6328 | 207.5646 | 0.6933 | 1.9595 |
| Tb927.9.14100 | 358.7512 | 306.9742 | 240.6757 | 191.1771 | 188.1656 | 178.5929 | 0.6929 | 2.4632 |
| Tb927.11.2350 | 245.8110 | 268.8999 | 348.4783 | 152.5741 | 214.0345 | 168.6710 | 0.6924 | 1.8495 |
| Tb927.10.11960 | 275.7070 | 399.7803 | 368.5347 | 190.8095 | 244.5229 | 213.9146 | 0.6919 | 2.2921 |
| Tb927.10.8600 | 149.4797 | 73.7690 | 117.8308 | 62.1326 | 66.2121 | 80.9621 | 0.6918 | 0.9801 |
| Tb927.4.390 | 16.6089 | 21.4168 | 15.0422 | 11.0294 | 7.3911 | 14.6843 | 0.6904 | 0.3426 |
| Tb927.7.5960 | 122.9055 | 57.1115 | 100.2815 | 28.3089 | 67.4440 | 76.9934 | 0.6899 | 0.5605 |
| Tb927.9.2550 | 478.3350 | 590.1519 | 589.1540 | 333.0894 | 378.4870 | 319.4828 | 0.6892 | 3.8933 |
| Tb927.10.13560 | 112.9402 | 33.3150 | 100.2815 | 47.4266 | 60.0529 | 44.0529 | 0.6887 | 0.5847 |
| Tb927.11.5080 | 471.6914 | 466.4104 | 541.5203 | 263.2362 | 347.9986 | 309.9578 | 0.6841 | 3.1743 |
| Tb927.8.3200 | 332.1771 | 421.1971 | 423.6895 | 237.8685 | 241.1353 | 257.5706 | 0.6834 | 3.4410 |
| Tb927.11.11430 | 322.2118 | 273.6592 | 300.8446 | 191.1771 | 202.9479 | 163.1148 | 0.6814 | 2.6591 |
| Tb927.4.490 | 146.1579 | 126.1212 | 82.7323 | 49.2649 | 86.5377 | 84.5340 | 0.6810 | 0.8428 |
| Tb927.5.4040 | 179.3756 | 69.0097 | 62.6760 | 72.4267 | 55.1254 | 64.2934 | 0.6790 | 0.6216 |
| Tb927.7.4020 | 19.9306 | 54.7318 | 47.6337 | 36.0295 | 27.4087 | 13.8906 | 0.6781 | 0.4062 |
| Tb927.8.3440 | 152.8015 | 233.2052 | 127.8590 | 92.6474 | 105.6314 | 124.6181 | 0.6759 | 1.1571 |
| Tb927.1.800 | 259.0981 | 178.4734 | 270.7602 | 170.2212 | 97.3164 | 175.4179 | 0.6756 | 1.1001 |
| Tb927.7.2640 | 219.2369 | 128.5008 | 198.0560 | 65.8090 | 151.2100 | 123.4275 | 0.6752 | 0.8094 |
| Tb927.7.5410 | 23.2524 | 78.5283 | 10.0282 | 19.1177 | 26.1769 | 25.3999 | 0.6747 | 0.3049 |
| Tb927.11.14700 | 86.3660 | 61.8708 | 157.9434 | 79.4120 | 58.8210 | 53.9747 | 0.6741 | 0.6904 |
| Tb927.7.6830 | 192.6627 | 157.0566 | 185.5208 | 93.3827 | 116.1022 | 125.0150 | 0.6740 | 1.6561 |
| Tb927.7.3550 | 996.5312 | 1344.4993 | 1276.0826 | 830.5175 | 720.6343 | 722.3089 | 0.6737 | 4.3374 |
| Tb927.11.13370 | 69.7572 | 92.8061 | 75.2112 | 68.0149 | 57.8971 | 23.4155 | 0.6735 | 0.5564 |
| Tb927.2.5660 | 232.5240 | 152.2973 | 127.8590 | 94.1180 | 132.7322 | 92.0745 | 0.6727 | 1.0693 |
| Tb927.10.14350 | 106.2967 | 214.1680 | 77.7182 | 98.5297 | 102.2438 | 50.0060 | 0.6714 | 0.5905 |
| Tb927.4.4530 | 192.6627 | 164.1955 | 250.7038 | 123.5298 | 103.4757 | 155.1773 | 0.6706 | 1.3338 |
| Tb927.11.14050 | 29.8959 | 95.1858 | 25.0704 | 34.9266 | 29.8724 | 30.5592 | 0.6706 | 0.4160 |
| Tb927.6.4370 | 265.7417 | 204.6495 | 190.5349 | 161.0300 | 132.1163 | 119.8557 | 0.6702 | 1.6754 |
| Tb927.9.12900 | 136.1926 | 76.1486 | 62.6760 | 43.0149 | 77.9147 | 50.0060 | 0.6695 | 0.6485 |
| Tb927.5.2880 | 116.2620 | 95.1858 | 97.7745 | 75.3679 | 53.2777 | 65.0872 | 0.6694 | 1.1101 |
| Tb927.4.2930 | 388.6472 | 214.1680 | 177.9997 | 154.0446 | 194.9408 | 138.5087 | 0.6691 | 1.0269 |
| Tb927.5.297b | 16.6089 | 7.1389 | 15.0422 | 9.1912 | 10.4708 | 4.3656 | 0.6686 | 0.2511 |
| Tb927.6.4430 | 132.8708 | 66.6301 | 220.6194 | 65.8090 | 86.8457 | 111.9182 | 0.6669 | 0.6178 |
| Tb927.10.9620 | 43.1830 | 88.0469 | 110.3097 | 66.1767 | 53.2777 | 34.1311 | 0.6659 | 0.5898 |
| Tb927.9.12850 | 614.5276 | 797.1810 | 947.6605 | 519.1194 | 514.9147 | 457.5946 | 0.6658 | 2.9522 |
| Tb927.11.7130 | 209.2716 | 109.4637 | 80.2252 | 96.3239 | 84.3820 | 68.2622 | 0.6652 | 0.7475 |
| Tb927.10.11370 | 36.5395 | 61.8708 | 27.5774 | 19.1177 | 25.5610 | 35.3217 | 0.6646 | 0.4734 |
| Tb927.2.650 | 16.6089 | 7.1389 | 20.0563 | 4.4118 | 6.4672 | 16.6687 | 0.6645 | 0.2268 |
| Tb927.10.11020 | 156.1232 | 233.2052 | 82.7323 | 95.9562 | 98.8562 | 103.5839 | 0.6638 | 0.8094 |
| Tb927.9.11820 | 534.8051 | 321.2521 | 275.7742 | 229.7802 | 271.9316 | 208.7552 | 0.6632 | 1.3515 |
| Tb927.11.6340 | 86.3660 | 140.3990 | 145.4082 | 68.0149 | 97.6244 | 71.0403 | 0.6630 | 0.9908 |
| Tb927.11.4800 | 451.7608 | 916.1633 | 559.0696 | 399.6337 | 428.9930 | 392.5074 | 0.6627 | 1.5576 |
| Tb927.9.10650 | 63.1136 | 218.9273 | 47.6337 | 63.9708 | 61.5927 | 84.1371 | 0.6619 | 0.4401 |
| Tb927.6.3820 | 328.8553 | 259.3813 | 260.7320 | 230.1478 | 157.6772 | 148.4305 | 0.6581 | 1.5144 |
| Tb927.10.14300 | 514.8745 | 514.0033 | 466.3092 | 334.9276 | 299.3404 | 314.7203 | 0.6550 | 4.3587 |
| Tb927.3.2330 | 328.8553 | 640.1245 | 656.8441 | 372.0601 | 358.7773 | 306.3860 | 0.6542 | 1.4293 |
| Tb927.11.960 | 558.0575 | 549.6980 | 566.5907 | 294.1187 | 376.6392 | 393.3012 | 0.6539 | 3.1259 |
| Tb927.9.910 | 3.3218 | 38.0743 | 10.0282 | 11.0294 | 7.3911 | 15.0812 | 0.6527 | 0.2142 |
| Tb927.10.4770 | 873.6257 | 730.5510 | 711.9989 | 454.7810 | 465.6406 | 550.0660 | 0.6520 | 3.8855 |
| Tb927.11.11730 | 166.0885 | 161.8158 | 87.7463 | 91.5444 | 100.3961 | 71.4371 | 0.6518 | 0.9388 |
| Tb927.2.2360 | 79.7225 | 154.6769 | 210.5912 | 96.6915 | 68.0599 | 120.6494 | 0.6518 | 0.7045 |
| Tb927.7.4330 | 279.0287 | 345.0485 | 288.3094 | 200.7360 | 210.3390 | 171.0523 | 0.6517 | 2.3741 |
| Tb927.11.14070 | 813.8338 | 485.4475 | 518.9570 | 352.2071 | 367.7082 | 433.3853 | 0.6506 | 1.8413 |
| Tb927.7.2250 | 63.1136 | 121.3619 | 45.1267 | 51.1031 | 53.8936 | 42.0685 | 0.6506 | 0.6013 |
| Tb927.7.1960 | 142.8361 | 157.0566 | 152.9293 | 90.4415 | 93.3129 | 105.5682 | 0.6501 | 1.6663 |
| Tb927.9.2620 | 122.9055 | 33.3150 | 20.0563 | 47.0590 | 35.7237 | 27.7811 | 0.6497 | 0.3329 |
| Tb927.7.6010 | 69.7572 | 78.5283 | 80.2252 | 53.3090 | 54.5095 | 38.0998 | 0.6496 | 0.8662 |
| Tb927.10.920 | 83.0443 | 35.6947 | 107.8027 | 43.7501 | 53.2777 | 46.8310 | 0.6486 | 0.5847 |
| Tb927.2.3730 | 488.3003 | 711.5138 | 671.8863 | 401.4720 | 400.3524 | 398.0636 | 0.6481 | 3.1051 |
| Tb927.11.11950 | 109.6184 | 49.9725 | 165.4645 | 43.7501 | 58.8210 | 104.7745 | 0.6478 | 0.4787 |
| Tb927.8.6510 | 93.0096 | 180.8530 | 77.7182 | 70.2208 | 84.3820 | 71.0403 | 0.6477 | 0.7583 |
| Tb927.11.11100 | 199.3062 | 261.7609 | 248.1968 | 118.3828 | 149.0543 | 187.3241 | 0.6471 | 1.4155 |

| | | | | | | | | |
|---|---|---|---|---|---|---|---|---|
| Tb927.11.3220 | 521.5180 | 468.7900 | 767.1538 | 404.0455 | 378.7949 | 341.7077 | 0.6455 | 2.0070 |
| Tb927.3.3490 | 76.4007 | 33.3150 | 75.2112 | 34.5589 | 52.0458 | 30.5592 | 0.6453 | 0.5325 |
| Tb927.7.7060 | 19.9306 | 16.6575 | 67.6900 | 19.8530 | 31.7202 | 15.4780 | 0.6445 | 0.3107 |
| Tb927.10.2940 | 322.2118 | 385.5025 | 431.2106 | 208.0889 | 233.1283 | 290.1142 | 0.6441 | 2.0230 |
| Tb927.6.4240 | 162.7668 | 35.6947 | 150.4223 | 58.8237 | 67.7519 | 95.6464 | 0.6429 | 0.4604 |
| Tb927.10.4700 | 23.2524 | 66.6301 | 32.5915 | 22.0589 | 28.0247 | 29.7655 | 0.6382 | 0.4426 |
| Tb927.10.15460 | 292.3158 | 514.0033 | 343.4643 | 261.7656 | 241.4433 | 239.7113 | 0.6371 | 1.6474 |
| Tb927.11.3110 | 382.0036 | 402.1600 | 696.9567 | 341.5453 | 290.7174 | 323.0546 | 0.6361 | 1.4565 |
| Tb927.5.1170 | 132.8708 | 183.2327 | 112.8167 | 82.3532 | 93.6209 | 101.2026 | 0.6348 | 1.1573 |
| Tb927.11.7260 | 76.4007 | 59.4911 | 95.2675 | 65.8090 | 34.7999 | 48.4185 | 0.6338 | 0.6470 |
| Tb927.11.11650 | 345.4642 | 421.1971 | 315.8868 | 277.2068 | 234.6681 | 186.9272 | 0.6330 | 1.7399 |
| Tb927.11.13520 | 199.3062 | 102.3247 | 90.2534 | 64.3385 | 70.8316 | 115.4900 | 0.6329 | 0.6440 |
| Tb927.10.6460 | 634.4582 | 542.5590 | 1027.8858 | 495.5899 | 435.1522 | 492.5194 | 0.6329 | 1.5776 |
| Tb927.5.1330 | 322.2118 | 283.1777 | 162.9575 | 191.5448 | 165.9922 | 136.1274 | 0.6325 | 1.0939 |
| Tb927.11.3960 | 1016.4619 | 563.9758 | 834.8438 | 533.4577 | 506.2918 | 513.5537 | 0.6323 | 1.9768 |
| Tb927.11.13150 | 259.0981 | 506.8644 | 348.4783 | 242.2802 | 222.6575 | 257.9675 | 0.6323 | 1.4000 |
| Tb927.10.9330 | 793.9032 | 925.6818 | 1052.9561 | 568.0166 | 678.1353 | 546.0973 | 0.6320 | 3.3485 |
| Tb927.6.2500 | 36.5395 | 66.6301 | 40.1126 | 33.8236 | 24.3291 | 35.3217 | 0.6318 | 0.5445 |
| Tb927.8.2390 | 328.8553 | 537.7997 | 343.4643 | 244.4861 | 322.1297 | 216.6927 | 0.6312 | 1.3427 |
| Tb927.10.7280 | 46.5048 | 92.8061 | 135.3801 | 47.0590 | 61.2847 | 71.0403 | 0.6290 | 0.5951 |
| Tb927.11.365 | 49.8266 | 76.1486 | 45.1267 | 36.3972 | 43.4228 | 31.3530 | 0.6287 | 0.6327 |
| Tb927.10.1850 | 89.6878 | 114.2230 | 45.1267 | 52.2061 | 55.1254 | 53.9747 | 0.6259 | 0.6593 |
| Tb927.10.7620 | 219.2369 | 221.3070 | 183.0138 | 108.8239 | 145.0507 | 150.0180 | 0.6247 | 1.5065 |
| Tb927.6.815 | 152.8015 | 35.6947 | 112.8167 | 38.9707 | 87.4616 | 67.4684 | 0.6244 | 0.4173 |
| Tb927.10.11160 | 528.1616 | 506.8644 | 511.4358 | 322.7952 | 355.0817 | 324.2453 | 0.6240 | 4.3098 |
| Tb927.11.10930 | 275.7070 | 242.7238 | 275.7742 | 150.7358 | 162.2967 | 202.4052 | 0.6224 | 1.8496 |
| Tb927.1.2550 | 3.3218 | 26.1761 | 12.5352 | 12.1324 | 8.0070 | 7.9375 | 0.6208 | 0.2177 |
| Tb927.10.6210 | 342.1424 | 168.9548 | 340.9572 | 164.7064 | 172.1515 | 216.2958 | 0.6183 | 1.0166 |
| Tb927.3.2740 | 548.0922 | 490.2068 | 516.4499 | 334.9276 | 349.8464 | 325.8327 | 0.6179 | 4.2870 |
| Tb927.11.3910 | 102.9749 | 49.9725 | 65.1830 | 40.4413 | 45.8865 | 53.9747 | 0.6179 | 0.6568 |
| Tb927.9.10040 | 9.9653 | 11.8982 | 5.0141 | 8.4559 | 7.3911 | 1.5875 | 0.6176 | 0.1644 |
| Tb927.11.10500 | 89.6878 | 195.1309 | 100.2815 | 73.8973 | 64.6723 | 114.2994 | 0.6171 | 0.6314 |
| Tb927.8.3560 | 541.4486 | 590.1519 | 651.8300 | 411.0308 | 354.4658 | 401.2386 | 0.6160 | 3.6760 |
| Tb927.11.6490 | 338.8206 | 411.6786 | 350.9854 | 243.7508 | 236.8238 | 240.5050 | 0.6159 | 3.0330 |
| Tb927.4.4060 | 229.2022 | 99.9451 | 150.4223 | 114.7063 | 114.5624 | 80.9621 | 0.6151 | 0.7851 |
| Tb927.7.820 | 690.9283 | 537.7997 | 764.6467 | 411.7661 | 458.8654 | 429.4166 | 0.6145 | 2.8733 |
| Tb927.5.2780 | 166.0885 | 228.4459 | 255.7179 | 140.4417 | 121.9535 | 165.0992 | 0.6145 | 1.3471 |
| Tb927.10.8810 | 876.9475 | 1020.8676 | 634.2807 | 530.8842 | 590.9817 | 532.2067 | 0.6140 | 2.2998 |
| Tb927.11.1670 | 704.2154 | 468.7900 | 528.9851 | 344.8541 | 378.7949 | 382.9825 | 0.6140 | 2.3890 |
| Tb927.10.11585 | 112.9402 | 226.0663 | 130.3660 | 106.9857 | 114.2544 | 87.7089 | 0.6128 | 0.8758 |
| Tb927.11.12620 | 83.0443 | 83.2876 | 172.9857 | 69.1179 | 94.8527 | 58.7372 | 0.6120 | 0.6340 |
| Tb927.8.3040 | 69.7572 | 80.9079 | 112.8167 | 73.1620 | 43.1149 | 57.1497 | 0.6119 | 0.7016 |
| Tb927.1.730 | 119.5837 | 233.2052 | 218.1123 | 144.8534 | 128.7287 | 103.1870 | 0.6102 | 0.9633 |
| Tb927.4.2940 | 209.2716 | 276.0388 | 218.1123 | 156.6182 | 182.6223 | 122.6338 | 0.6100 | 1.3549 |
| Tb927.10.9890 | 26.5742 | 64.2504 | 5.0141 | 18.0148 | 28.0247 | 17.0655 | 0.6095 | 0.2362 |
| Tb927.11.3670 | 6.6435 | 7.1389 | 7.5211 | 3.6765 | 7.0832 | 3.1750 | 0.6093 | 0.1689 |
| Tb927.8.8030 | 23.2524 | 64.2504 | 147.9153 | 36.3972 | 41.8830 | 77.3902 | 0.6086 | 0.3307 |
| Tb927.7.970 | 96.3314 | 52.3522 | 52.6478 | 41.5443 | 54.5095 | 34.1311 | 0.6085 | 0.5762 |
| Tb927.2.4830 | 1341.9954 | 987.5526 | 1118.1391 | 725.0025 | 726.4856 | 803.6679 | 0.6085 | 3.8081 |
| Tb927.9.12980 | 132.8708 | 114.2230 | 55.1548 | 42.6472 | 62.5166 | 92.8683 | 0.6037 | 0.5181 |
| Tb927.3.2340 | 162.7668 | 252.2424 | 315.8868 | 169.1182 | 137.6596 | 177.4022 | 0.6036 | 1.1168 |
| Tb927.11.9280 | 398.6125 | 528.2812 | 438.7317 | 287.5010 | 320.8978 | 294.4798 | 0.6021 | 2.7347 |
| Tb927.9.2560 | 16.6089 | 92.8061 | 85.2393 | 45.5884 | 50.1980 | 34.1311 | 0.6012 | 0.3685 |
| Tb927.11.6420 | 1371.8913 | 1532.4913 | 1531.8005 | 912.8708 | 1064.6293 | 951.3046 | 0.6007 | 5.8236 |
| Tb927.4.1190 | 328.8553 | 261.7609 | 177.9997 | 148.8976 | 139.8154 | 216.2958 | 0.6007 | 0.9814 |
| Tb927.10.1550 | 275.7070 | 245.1034 | 248.1968 | 155.8829 | 190.9373 | 158.7492 | 0.6003 | 1.9478 |
| Tb927.9.13280 | 305.6029 | 340.2892 | 270.7602 | 187.1330 | 245.4468 | 171.8460 | 0.6001 | 1.5983 |
| Tb927.7.1170 | 179.3756 | 183.2327 | 245.6898 | 145.9564 | 123.8013 | 132.9525 | 0.5997 | 1.5170 |
| Tb927.6.4320 | 39.8612 | 54.7318 | 7.5211 | 24.6324 | 24.0211 | 18.6530 | 0.5987 | 0.2849 |
| Tb927.7.1310 | 352.1077 | 533.0404 | 381.0698 | 236.3979 | 296.5687 | 306.7828 | 0.5976 | 1.6498 |
| Tb927.9.2670 | 408.5778 | 402.1600 | 253.2109 | 220.5890 | 202.0240 | 279.3986 | 0.5976 | 1.3294 |
| Tb927.4.2750 | 411.8996 | 483.0679 | 646.8159 | 316.5452 | 384.6462 | 322.2609 | 0.5950 | 1.8358 |
| Tb927.6.4200 | 724.1460 | 428.3361 | 554.0555 | 333.8247 | 394.8090 | 397.2699 | 0.5937 | 1.7236 |
| Tb927.10.12310 | 122.9055 | 168.9548 | 127.8590 | 89.7062 | 82.2262 | 107.9495 | 0.5927 | 1.0951 |
| Tb927.11.9120 | 6.6435 | 4.7593 | 12.5352 | 5.1471 | 3.6956 | 7.1437 | 0.5922 | 0.1714 |
| Tb927.10.5910 | 305.6029 | 326.0113 | 386.0839 | 228.3096 | 237.1318 | 211.9302 | 0.5908 | 2.4035 |
| Tb927.9.12570 | 19.9306 | 9.5186 | 20.0563 | 19.1177 | 3.6956 | 9.9218 | 0.5897 | 0.1997 |
| Tb927.10.3780 | 577.9881 | 454.5122 | 388.5910 | 329.0452 | 322.7456 | 288.1298 | 0.5894 | 2.1299 |
| Tb927.8.3880 | 3.3218 | 64.2504 | 10.0282 | 11.0294 | 16.0141 | 25.3999 | 0.5890 | 0.1766 |
| Tb927.8.2450 | 385.3254 | 216.5477 | 323.4080 | 188.6036 | 215.2664 | 208.3583 | 0.5874 | 1.3549 |
| Tb927.11.16480 | 106.2967 | 133.2601 | 170.4786 | 97.0592 | 61.9006 | 115.4900 | 0.5873 | 0.7411 |
| Tb927.10.6820 | 461.7261 | 535.4201 | 584.1400 | 328.6776 | 402.5081 | 323.8484 | 0.5869 | 2.4727 |
| Tb927.5.4190 | 16.6089 | 9.5186 | 27.5774 | 16.5442 | 10.4708 | 8.7312 | 0.5868 | 0.2530 |
| Tb927.6.1510 | 166.0885 | 59.4911 | 210.5912 | 82.7209 | 89.9253 | 117.0775 | 0.5863 | 0.5206 |

| | | | | | | | | |
|---|---|---|---|---|---|---|---|---|
| Tb927.8.1550 | 202.6280 | 123.7415 | 193.0420 | 138.2358 | 99.4722 | 106.7588 | 0.5858 | 0.9865 |
| Tb927.9.12400 | 225.8804 | 378.3635 | 451.2669 | 250.0009 | 221.4257 | 236.1394 | 0.5852 | 1.2144 |
| Tb927.5.4260 | 19.9306 | 14.2779 | 17.5493 | 11.7647 | 8.3150 | 14.2874 | 0.5842 | 0.2809 |
| Tb927.11.3240 | 239.1675 | 211.7884 | 288.3094 | 175.3682 | 162.6047 | 155.1773 | 0.5842 | 1.7466 |
| Tb927.11.10610 | 119.5837 | 349.8078 | 155.4364 | 162.8682 | 127.4968 | 128.9837 | 0.5838 | 0.6100 |
| Tb927.8.7760 | 611.2058 | 345.0485 | 150.4223 | 245.2214 | 227.5849 | 262.7299 | 0.5837 | 0.5824 |
| Tb927.11.16730 | 93.0096 | 166.5751 | 92.7604 | 79.0444 | 90.8492 | 66.6747 | 0.5831 | 0.7515 |
| Tb927.7.2390 | 49.8266 | 2.3796 | 42.6197 | 18.7501 | 12.6265 | 31.3530 | 0.5825 | 0.1983 |
| Tb927.10.8130 | 19.9306 | 40.4540 | 52.6478 | 22.4265 | 18.4778 | 35.7186 | 0.5821 | 0.3602 |
| Tb927.7.1290 | 106.2967 | 142.7787 | 122.8449 | 77.2061 | 106.8633 | 65.0872 | 0.5820 | 0.8347 |
| Tb927.5.3780 | 152.8015 | 126.1212 | 183.0138 | 114.7063 | 86.2297 | 107.9495 | 0.5808 | 1.0825 |
| Tb927.11.9370 | 305.6029 | 333.1503 | 265.7461 | 170.2212 | 224.5053 | 209.9458 | 0.5806 | 1.7340 |
| Tb927.6.3720 | 408.5778 | 504.4847 | 431.2106 | 302.5746 | 283.6343 | 315.9109 | 0.5805 | 2.8635 |
| Tb927.7.1800 | 26.5742 | 80.9079 | 100.2815 | 54.0443 | 40.3432 | 46.4341 | 0.5803 | 0.4412 |
| Tb927.10.680 | 1062.9666 | 928.0615 | 965.2098 | 644.4875 | 663.6610 | 666.7467 | 0.5784 | 5.8263 |
| Tb927.10.6020 | 49.8266 | 59.4911 | 95.2675 | 40.8090 | 61.5927 | 35.3217 | 0.5775 | 0.5150 |
| Tb927.11.10970 | 285.6723 | 199.8902 | 203.0701 | 151.4711 | 150.9020 | 155.9711 | 0.5762 | 1.5484 |
| Tb927.11.6040 | 3.3218 | 16.6575 | 17.5493 | 7.3530 | 10.1628 | 8.3343 | 0.5746 | 0.2052 |
| Tb927.3.2080 | 408.5778 | 247.4831 | 125.3519 | 179.7800 | 194.3249 | 147.6368 | 0.5745 | 0.6240 |
| Tb927.10.3880 | 690.9283 | 652.0227 | 689.4356 | 464.3398 | 489.6617 | 409.5730 | 0.5741 | 3.7021 |
| Tb927.3.830 | 285.6723 | 147.5380 | 250.7038 | 167.2800 | 154.9056 | 134.9368 | 0.5725 | 0.9949 |
| Tb927.3.3790 | 229.2022 | 287.9370 | 328.4220 | 187.1330 | 195.5567 | 189.3084 | 0.5717 | 1.8407 |
| Tb927.7.540 | 2478.0410 | 2308.2555 | 2381.6865 | 1539.7111 | 1620.8111 | 1659.3261 | 0.5714 | 9.6885 |
| Tb927.11.16340 | 352.1077 | 461.6511 | 503.9147 | 313.6040 | 283.9422 | 294.0829 | 0.5707 | 2.1969 |
| Tb927.7.4920 | 79.7225 | 90.4265 | 72.7041 | 51.8384 | 57.8971 | 53.9747 | 0.5703 | 0.8446 |
| Tb927.7.3080 | 96.3314 | 157.0566 | 215.6053 | 92.6474 | 108.7111 | 117.0775 | 0.5698 | 0.7881 |
| Tb927.11.6440 | 159.4450 | 199.8902 | 85.2393 | 104.0445 | 105.6314 | 90.4870 | 0.5658 | 0.7255 |
| Tb927.10.1660 | 312.2465 | 342.6689 | 516.4499 | 243.3832 | 297.1846 | 253.2050 | 0.5652 | 1.3549 |
| Tb927.10.1680 | 122.9055 | 130.8805 | 183.0138 | 100.0003 | 80.3784 | 116.2838 | 0.5647 | 0.9108 |
| Tb927.8.7520 | 59.7919 | 109.4637 | 77.7182 | 62.8679 | 42.4989 | 63.4997 | 0.5629 | 0.6060 |
| Tb927.5.520 | 1654.2418 | 1580.0842 | 1429.0119 | 1009.1946 | 1041.5321 | 1102.5132 | 0.5629 | 6.1228 |
| Tb927.7.2010 | 176.0539 | 138.0194 | 115.3238 | 89.3385 | 86.5377 | 113.1088 | 0.5628 | 0.9706 |
| Tb927.8.5240 | 195.9845 | 176.0937 | 200.5631 | 125.7357 | 98.5483 | 163.5117 | 0.5627 | 1.0089 |
| Tb927.11.13310 | 166.0885 | 211.7884 | 218.1123 | 127.2063 | 171.8436 | 105.5682 | 0.5626 | 0.9908 |
| Tb927.11.16230 | 574.6663 | 518.7626 | 483.8584 | 344.1188 | 327.3650 | 394.8887 | 0.5619 | 2.7225 |
| Tb927.4.1710 | 89.6878 | 109.4637 | 82.7323 | 61.0296 | 52.0458 | 78.5809 | 0.5618 | 0.7465 |
| Tb927.9.10140 | 328.8553 | 497.3458 | 704.4778 | 341.1776 | 362.1649 | 338.5327 | 0.5602 | 1.1211 |
| Tb927.11.10540 | 255.7763 | 356.9467 | 315.8868 | 194.1183 | 244.2149 | 194.4678 | 0.5592 | 1.5530 |
| Tb927.10.12510 | 39.8612 | 40.4540 | 57.6619 | 30.1472 | 34.4919 | 29.3686 | 0.5584 | 0.5212 |
| Tb927.11.11260 | 106.2967 | 187.9919 | 268.2531 | 157.3535 | 110.2509 | 117.0775 | 0.5578 | 0.6727 |
| Tb927.10.1720 | 192.6627 | 276.0388 | 220.6194 | 149.2652 | 143.2030 | 178.5929 | 0.5576 | 1.3410 |
| Tb927.9.12590 | 26.5742 | 7.1389 | 20.0563 | 17.6471 | 4.9274 | 13.4937 | 0.5574 | 0.1971 |
| Tb927.11.13960 | 73.0790 | 71.3893 | 140.3942 | 59.5590 | 86.2297 | 48.4185 | 0.5564 | 0.5209 |
| Tb927.10.13900 | 465.0479 | 356.9467 | 288.3094 | 279.7804 | 236.2079 | 235.3457 | 0.5562 | 1.4708 |
| Tb927.9.13470 | 33.2177 | 23.7964 | 5.0141 | 13.9706 | 11.7026 | 15.8749 | 0.5559 | 0.2274 |
| Tb927.11.7450 | 9.9653 | 88.0469 | 40.1126 | 31.9854 | 36.0317 | 27.3842 | 0.5554 | 0.2685 |
| Tb927.10.12050 | 744.0767 | 656.7820 | 599.1822 | 486.3987 | 399.1205 | 472.6758 | 0.5553 | 2.7160 |
| Tb927.10.6415 | 86.3660 | 83.2876 | 75.2112 | 54.4120 | 72.9873 | 38.8936 | 0.5535 | 0.5943 |
| Tb927.11.3890 | 1903.3747 | 1865.6416 | 2148.5319 | 1291.5485 | 1379.6758 | 1369.2119 | 0.5511 | 6.5368 |
| Tb927.10.8400 | 126.2273 | 45.2133 | 15.0422 | 45.2207 | 21.5574 | 59.1341 | 0.5506 | 0.2373 |
| Tb927.8.4560 | 627.8147 | 666.3006 | 461.2951 | 359.9277 | 405.8957 | 432.1947 | 0.5500 | 1.9595 |
| Tb927.7.6850 | 199.3062 | 159.4362 | 147.9153 | 107.3533 | 107.4792 | 129.3806 | 0.5500 | 1.1821 |
| Tb927.2.4780 | 465.0479 | 418.8175 | 240.6757 | 229.4125 | 257.4574 | 279.7955 | 0.5483 | 1.0693 |
| Tb927.5.2370 | 112.9402 | 257.0016 | 190.5349 | 146.3240 | 128.1128 | 111.9182 | 0.5482 | 0.7618 |
| Tb927.4.3870 | 511.5527 | 364.0857 | 466.3092 | 290.0745 | 307.0395 | 317.4984 | 0.5470 | 2.1006 |
| Tb927.2.3400 | 461.7261 | 290.3167 | 335.9432 | 273.8980 | 206.3354 | 260.7456 | 0.5470 | 1.2809 |
| Tb927.11.1220 | 5500.8524 | 5377.9973 | 5031.6262 | 3716.9245 | 3517.5575 | 3655.2005 | 0.5465 | 11.4516 |
| Tb927.5.3860 | 53.1483 | 207.0291 | 2.5070 | 50.7355 | 53.5856 | 76.1996 | 0.5458 | 0.1713 |
| Tb927.11.12390 | 172.7321 | 133.2601 | 117.8308 | 93.0150 | 92.6970 | 102.7901 | 0.5443 | 1.0536 |
| Tb927.2.2530 | 219.2369 | 85.6672 | 313.3798 | 158.0888 | 118.5659 | 146.8430 | 0.5439 | 0.5025 |
| Tb927.4.3420 | 89.6878 | 64.2504 | 2.5070 | 44.8531 | 36.3397 | 25.3999 | 0.5435 | 0.1916 |
| Tb927.5.3890 | 235.8457 | 192.7512 | 218.1123 | 143.0152 | 116.7181 | 183.3553 | 0.5433 | 1.0589 |
| Tb927.10.2050 | 338.8206 | 347.4281 | 436.2247 | 251.8391 | 278.3989 | 241.6957 | 0.5427 | 1.9915 |
| Tb927.5.2630 | 235.8457 | 116.6026 | 208.0842 | 134.1916 | 123.8013 | 124.2213 | 0.5426 | 0.8554 |
| Tb927.10.7030 | 235.8457 | 197.5105 | 110.3097 | 115.4416 | 138.5835 | 117.8713 | 0.5392 | 0.7790 |
| Tb927.11.15255 | 225.8804 | 176.0937 | 198.0560 | 128.3093 | 147.5144 | 134.9368 | 0.5388 | 1.4171 |
| Tb927.8.1910 | 152.8015 | 237.9645 | 62.6760 | 119.4857 | 103.7837 | 89.2964 | 0.5381 | 0.4566 |
| Tb927.11.1180 | 49.8266 | 54.7318 | 90.2534 | 48.8972 | 41.8830 | 44.4498 | 0.5366 | 0.5550 |
| Tb927.3.5170 | 378.6819 | 302.2149 | 305.8587 | 228.6773 | 182.0063 | 267.8893 | 0.5364 | 1.3326 |
| Tb927.10.8290 | 109.6184 | 52.3522 | 70.1971 | 42.6472 | 58.2051 | 57.1497 | 0.5363 | 0.5361 |
| Tb927.4.4260 | 43.1830 | 28.5557 | 27.5774 | 27.5736 | 24.6371 | 15.4780 | 0.5355 | 0.3472 |
| Tb927.10.15280 | 943.3829 | 954.2376 | 874.9564 | 590.8108 | 673.5159 | 647.6968 | 0.5353 | 4.2710 |
| Tb927.4.2240 | 232.5240 | 237.9645 | 177.9997 | 158.8241 | 109.6350 | 178.9897 | 0.5350 | 0.9271 |
| Tb927.10.4910 | 176.0539 | 223.6866 | 200.5631 | 145.5887 | 143.5109 | 126.9994 | 0.5350 | 1.4111 |

| | | | | | | | | |
|---|---|---|---|---|---|---|---|---|
| Tb927.10.13140 | 16.6089 | 28.5557 | 22.5633 | 27.2060 | 12.0106 | 7.9375 | 0.5342 | 0.2234 |
| Tb927.8.4630 | 33.2177 | 66.6301 | 32.5915 | 32.7207 | 40.3432 | 19.0499 | 0.5334 | 0.3376 |
| Tb927.3.3770 | 252.4546 | 297.4556 | 298.3376 | 184.5595 | 216.8062 | 186.5303 | 0.5332 | 1.7469 |
| Tb927.7.460 | 1528.0146 | 1644.3346 | 1491.6879 | 974.2680 | 1099.7371 | 1152.1224 | 0.5325 | 4.6855 |
| Tb927.6.2470 | 1760.5385 | 1539.6302 | 1714.8143 | 1143.0186 | 1102.2009 | 1218.4002 | 0.5324 | 5.5649 |
| Tb927.5.4270 | 112.9402 | 78.5283 | 223.1264 | 75.3679 | 90.8492 | 121.0463 | 0.5321 | 0.4796 |
| Tb927.11.2140 | 126.2273 | 59.4911 | 47.6337 | 56.6178 | 44.6547 | 57.9435 | 0.5309 | 0.4480 |
| Tb927.3.5100 | 494.9438 | 335.5299 | 611.7174 | 307.7216 | 327.6730 | 362.3451 | 0.5301 | 1.2175 |
| Tb927.10.9130 | 315.5682 | 297.4556 | 308.3657 | 238.6038 | 198.6364 | 200.8177 | 0.5289 | 1.8560 |
| Tb927.5.2440 | 3637.3390 | 2948.3800 | 3108.7277 | 2181.9927 | 2320.1959 | 2207.8046 | 0.5287 | 5.3262 |
| Tb927.11.13700 | 13.2871 | 16.6575 | 102.7886 | 35.6619 | 28.9486 | 28.1780 | 0.5281 | 0.2087 |
| Tb927.4.3300 | 239.1675 | 297.4556 | 426.1965 | 195.5889 | 225.1212 | 250.0300 | 0.5276 | 1.0648 |
| Tb927.7.7170 | 288.9941 | 276.0388 | 363.5206 | 229.7802 | 239.5955 | 175.8147 | 0.5259 | 1.3159 |
| Tb927.8.5660 | 89.6878 | 142.7787 | 77.7182 | 40.0737 | 91.4651 | 84.5340 | 0.5259 | 0.4454 |
| Tb927.4.580 | 139.5144 | 207.0291 | 102.7886 | 101.1033 | 111.1748 | 100.8057 | 0.5253 | 0.7546 |
| Tb927.7.2020 | 172.7321 | 121.3619 | 155.4364 | 103.3092 | 104.7075 | 102.7901 | 0.5230 | 1.0794 |
| Tb927.8.2840 | 159.4450 | 233.2052 | 283.2953 | 144.4858 | 160.1409 | 169.0679 | 0.5228 | 1.0269 |
| Tb927.8.3800 | 195.9845 | 130.8805 | 170.4786 | 116.5445 | 116.4101 | 110.7276 | 0.5228 | 1.0939 |
| Tb927.6.1700 | 122.9055 | 73.7690 | 130.3660 | 78.6767 | 89.3094 | 59.1341 | 0.5180 | 0.6141 |
| Tb927.6.2420 | 435.1520 | 309.3538 | 270.7602 | 223.8978 | 208.4912 | 273.0486 | 0.5179 | 1.1436 |
| Tb927.10.1350 | 717.5025 | 813.8385 | 737.0693 | 515.0753 | 540.7837 | 531.8098 | 0.5174 | 3.9849 |
| Tb927.11.16575 | 63.1136 | 59.4911 | 142.9012 | 68.0149 | 48.6582 | 69.8497 | 0.5171 | 0.4376 |
| Tb927.3.4570 | 156.1232 | 161.8158 | 200.5631 | 124.2651 | 111.1748 | 128.1900 | 0.5168 | 1.1742 |
| Tb927.9.1670 | 295.6376 | 335.5299 | 383.5769 | 224.2655 | 294.1050 | 192.0865 | 0.5165 | 1.1703 |
| Tb927.3.4030 | 3946.2637 | 3835.9875 | 3890.9237 | 2677.9503 | 2920.7245 | 2561.4184 | 0.5160 | 7.6507 |
| Tb927.10.3520 | 242.4893 | 166.5751 | 72.7041 | 87.8679 | 131.8083 | 115.0932 | 0.5156 | 0.4627 |
| Tb927.3.3330 | 36.5395 | 14.2779 | 75.2112 | 16.9118 | 36.3397 | 34.9248 | 0.5153 | 0.2402 |
| Tb927.5.940 | 109.6184 | 23.7964 | 65.1830 | 60.2943 | 48.0423 | 28.9717 | 0.5144 | 0.2923 |
| Tb927.7.6030 | 53.1483 | 78.5283 | 90.2534 | 64.3385 | 48.0423 | 44.4498 | 0.5136 | 0.5424 |
| Tb927.11.8980 | 3627.3737 | 3493.3186 | 3778.1069 | 2388.6111 | 2489.2678 | 2760.2518 | 0.5129 | 6.3945 |
| Tb927.2.2440 | 594.5970 | 825.7368 | 722.0271 | 465.4428 | 544.4792 | 496.8850 | 0.5125 | 2.1816 |
| Tb927.9.9190 | 348.7859 | 423.5768 | 473.8303 | 279.7804 | 280.8626 | 317.8953 | 0.5108 | 1.8508 |
| Tb927.6.3620 | 282.3505 | 309.3538 | 416.1684 | 220.5890 | 242.0592 | 247.6488 | 0.5099 | 1.4424 |
| Tb927.9.15090 | 6.6435 | 61.8708 | 12.5352 | 13.2353 | 25.5610 | 19.0499 | 0.5099 | 0.1744 |
| Tb927.8.2000 | 408.5778 | 218.9273 | 386.0839 | 223.1625 | 209.7230 | 276.6205 | 0.5095 | 0.8934 |
| Tb927.4.840 | 561.3793 | 444.9936 | 536.5062 | 357.7218 | 382.7985 | 339.7233 | 0.5094 | 2.3115 |
| Tb927.10.2410 | 229.2022 | 152.2973 | 343.4643 | 204.4125 | 137.6596 | 167.4804 | 0.5089 | 0.6587 |
| Tb927.10.610 | 152.8015 | 54.7318 | 85.2393 | 94.1180 | 68.6758 | 40.8779 | 0.5089 | 0.3680 |
| Tb927.10.11360 | 195.9845 | 49.9725 | 172.9857 | 93.3827 | 99.4722 | 100.0120 | 0.5074 | 0.4042 |
| Tb927.2.2410 | 39.8612 | 69.0097 | 75.2112 | 47.0590 | 33.2600 | 50.7997 | 0.5071 | 0.4530 |
| Tb927.6.1430 | 249.1328 | 152.2973 | 243.1827 | 137.1328 | 159.8330 | 154.3836 | 0.5067 | 0.9763 |
| Tb927.9.10950 | 883.5910 | 663.9209 | 900.0268 | 601.4726 | 595.6011 | 523.0786 | 0.5058 | 2.1606 |
| Tb927.9.8490 | 205.9498 | 128.5008 | 72.7041 | 75.7356 | 108.4031 | 100.4089 | 0.5041 | 0.4881 |
| Tb927.11.7210 | 3700.4526 | 3759.8388 | 4066.4164 | 2670.5974 | 2764.5870 | 2696.3553 | 0.5041 | 9.1110 |
| Tb927.5.3280 | 2042.8890 | 1934.6513 | 2459.4047 | 1524.2699 | 1581.3918 | 1434.6960 | 0.5040 | 3.7146 |
| Tb927.10.12320 | 1016.4619 | 1299.2861 | 859.9142 | 790.4439 | 711.0874 | 740.1682 | 0.5039 | 1.9650 |
| Tb927.11.13610 | 149.4797 | 135.6398 | 268.2531 | 143.3828 | 96.0846 | 152.3992 | 0.5022 | 0.5951 |
| Tb927.3.2610 | 318.8900 | 466.4104 | 391.0980 | 252.9420 | 280.2467 | 301.6235 | 0.5021 | 1.5167 |
| Tb927.10.3770 | 418.5431 | 552.0776 | 704.4778 | 463.2369 | 345.8428 | 377.8231 | 0.5018 | 1.1866 |
| Tb927.10.9260 | 66.4354 | 57.1115 | 137.8871 | 83.4562 | 40.9591 | 61.1184 | 0.5004 | 0.3749 |
| Tb927.10.3170 | 418.5431 | 378.3635 | 320.9009 | 284.5598 | 231.2805 | 272.6518 | 0.4998 | 1.6081 |
| Tb927.8.4090 | 6.6435 | 16.6575 | 5.0141 | 9.9265 | 3.6956 | 6.7468 | 0.4993 | 0.1404 |
| Tb927.10.12910 | 36.5395 | 242.7238 | 245.6898 | 95.2209 | 166.3002 | 111.9182 | 0.4989 | 0.2917 |
| Tb927.4.3690 | 431.8302 | 149.9176 | 142.9012 | 147.4270 | 181.3904 | 180.1803 | 0.4989 | 0.4455 |
| Tb927.7.4370 | 275.7070 | 223.6866 | 152.9293 | 208.4566 | 135.1959 | 116.2838 | 0.4984 | 0.6360 |
| Tb927.7.2740 | 73.0790 | 9.5186 | 85.2393 | 39.7060 | 19.0937 | 59.5310 | 0.4984 | 0.1994 |
| Tb927.10.2220 | 292.3158 | 442.6139 | 361.0135 | 187.1330 | 237.4397 | 354.4076 | 0.4970 | 0.7789 |
| Tb927.8.6000 | 1258.9511 | 1368.2958 | 1143.2095 | 916.5472 | 859.8337 | 896.5361 | 0.4969 | 4.1888 |
| Tb927.4.1680 | 544.7704 | 490.2068 | 526.4781 | 342.6482 | 391.1135 | 373.0606 | 0.4936 | 2.5816 |
| Tb927.2.4400 | 5444.3823 | 5023.4303 | 5049.1754 | 3709.5715 | 3711.5744 | 3597.2570 | 0.4928 | 10.0025 |
| Tb927.10.9170 | 93.0096 | 116.6026 | 90.2534 | 74.6326 | 89.9253 | 48.8154 | 0.4924 | 0.5424 |
| Tb927.3.2700 | 142.8361 | 285.5574 | 223.1264 | 145.2211 | 169.9958 | 151.6055 | 0.4919 | 0.8042 |
| Tb927.8.1540 | 1235.6987 | 1151.7481 | 1098.0828 | 859.1941 | 826.5736 | 789.7773 | 0.4911 | 4.5152 |
| Tb927.3.1980 | 820.4774 | 873.3297 | 952.6746 | 663.2376 | 623.3178 | 599.6751 | 0.4910 | 3.5387 |
| Tb927.5.2540 | 112.9402 | 228.4459 | 105.2956 | 95.2209 | 90.5412 | 134.1431 | 0.4902 | 0.5085 |
| Tb927.11.13450 | 1272.2382 | 982.7933 | 1065.4913 | 797.0615 | 779.4553 | 779.8555 | 0.4902 | 3.1498 |
| Tb927.9.3870 | 322.2118 | 409.2989 | 468.8162 | 277.5745 | 282.0944 | 299.2423 | 0.4901 | 1.6202 |
| Tb927.2.3970 | 634.4582 | 999.4508 | 822.3086 | 603.6785 | 514.6068 | 636.5843 | 0.4900 | 1.5133 |
| Tb927.11.10410 | 265.7417 | 326.0113 | 230.6475 | 181.6183 | 204.7956 | 200.4209 | 0.4892 | 1.3169 |
| Tb927.9.7285 | 46.5048 | 166.5751 | 105.2956 | 70.2208 | 53.2777 | 105.5682 | 0.4891 | 0.3472 |
| Tb927.11.4740 | 664.3542 | 654.4023 | 656.8441 | 513.6047 | 490.2777 | 403.2230 | 0.4888 | 2.2763 |
| Tb927.6.4270 | 136.1926 | 54.7318 | 135.3801 | 65.0738 | 77.6068 | 88.5027 | 0.4879 | 0.4585 |
| Tb927.10.15490 | 504.9092 | 437.8547 | 621.7455 | 398.5308 | 359.7012 | 358.3763 | 0.4868 | 1.7236 |
| Tb927.6.3580 | 926.7740 | 473.5493 | 659.3511 | 517.2812 | 483.8104 | 463.5477 | 0.4862 | 1.0499 |

| | | | | | | | | |
|---|---|---|---|---|---|---|---|---|
| Tb927.6.2850 | 39.8612 | 80.9079 | 25.0704 | 32.7207 | 23.4052 | 48.8154 | 0.4856 | 0.2748 |
| Tb927.8.5030 | 109.6184 | 61.8708 | 97.7745 | 80.1473 | 48.6582 | 62.3091 | 0.4855 | 0.4954 |
| Tb927.6.4810 | 179.3756 | 92.8061 | 20.0563 | 77.5738 | 75.4510 | 53.9747 | 0.4854 | 0.2460 |
| Tb927.11.1290 | 126.2273 | 116.6026 | 125.3519 | 69.8532 | 82.8421 | 110.3307 | 0.4847 | 0.6920 |
| Tb927.4.1630 | 202.6280 | 680.5784 | 644.3089 | 363.6042 | 387.4179 | 344.4858 | 0.4845 | 0.5129 |
| Tb927.4.1250 | 99.6531 | 173.7141 | 110.3097 | 78.3091 | 115.7942 | 81.7558 | 0.4838 | 0.5821 |
| Tb927.5.2850 | 2262.1259 | 2056.0131 | 2321.5176 | 1681.9910 | 1495.4701 | 1568.4422 | 0.4838 | 5.0131 |
| Tb927.11.4520 | 398.6125 | 361.7060 | 436.2247 | 283.4568 | 247.9105 | 325.8327 | 0.4816 | 1.5266 |
| Tb927.6.2830 | 1375.2131 | 1232.6560 | 884.9846 | 858.4588 | 748.9669 | 890.5830 | 0.4814 | 1.6287 |
| Tb927.11.5380 | 146.1579 | 221.3070 | 130.3660 | 116.5445 | 127.4968 | 114.2994 | 0.4804 | 0.7887 |
| Tb927.9.10100 | 3089.2468 | 2827.0181 | 2915.6857 | 1980.5215 | 2139.1135 | 2206.2171 | 0.4803 | 6.1684 |
| Tb927.3.680 | 312.2465 | 366.4653 | 248.1968 | 236.7655 | 187.5497 | 240.9019 | 0.4801 | 1.1038 |
| Tb927.9.10060 | 3.3218 | 21.4168 | 22.5633 | 11.7647 | 20.6335 | 1.9844 | 0.4790 | 0.1207 |
| Tb927.7.1870 | 641.1018 | 816.2182 | 754.6186 | 534.1930 | 532.7766 | 526.2536 | 0.4787 | 2.7661 |
| Tb927.6.2660 | 13.2871 | 40.4540 | 45.1267 | 35.2942 | 27.4087 | 9.1281 | 0.4771 | 0.1972 |
| Tb927.3.4790 | 561.3793 | 630.6059 | 609.2103 | 398.8984 | 407.4355 | 490.5350 | 0.4770 | 2.1129 |
| Tb927.8.1600 | 391.9690 | 640.1245 | 574.1118 | 356.9865 | 377.5631 | 425.0510 | 0.4769 | 1.2592 |
| Tb927.4.3880 | 372.0383 | 437.8547 | 453.7740 | 268.3833 | 303.3439 | 339.7233 | 0.4761 | 1.6301 |
| Tb927.11.300 | 36.5395 | 38.0743 | 72.7041 | 53.3090 | 24.6371 | 28.5749 | 0.4761 | 0.2930 |
| Tb927.10.6880 | 56.4701 | 83.2876 | 92.7604 | 55.8825 | 52.0458 | 61.1184 | 0.4749 | 0.5654 |
| Tb927.3.1570 | 930.0958 | 987.5526 | 1065.4913 | 695.2230 | 754.2023 | 701.2746 | 0.4741 | 3.7097 |
| Tb927.4.4550 | 511.5527 | 421.1971 | 303.3517 | 314.7070 | 301.4961 | 269.8737 | 0.4740 | 1.1307 |
| Tb927.11.9590 | 362.0730 | 183.2327 | 200.5631 | 202.2066 | 182.9302 | 148.0336 | 0.4730 | 0.6590 |
| Tb927.11.1710 | 288.9941 | 309.3538 | 265.7461 | 175.3682 | 225.7371 | 221.8520 | 0.4721 | 1.2749 |
| Tb927.4.3830 | 69.7572 | 71.3893 | 130.3660 | 59.5590 | 56.9732 | 80.5652 | 0.4702 | 0.4670 |
| Tb927.6.2380 | 129.5491 | 247.4831 | 157.9434 | 131.6181 | 137.3517 | 120.6494 | 0.4679 | 0.7040 |
| Tb927.10.15000 | 23.2524 | 23.7964 | 60.1689 | 27.2060 | 32.9521 | 17.8593 | 0.4674 | 0.2511 |
| Tb927.11.9550 | 13.2871 | 14.2779 | 7.5211 | 1.1029 | 13.8584 | 10.3187 | 0.4670 | 0.1149 |
| Tb927.11.14780 | 76.4007 | 176.0937 | 107.8027 | 97.7945 | 84.0740 | 81.3590 | 0.4670 | 0.5181 |
| Tb927.10.11970 | 661.0324 | 521.1422 | 453.7740 | 366.9130 | 364.6286 | 448.4665 | 0.4662 | 1.3755 |
| Tb927.1.780 | 265.7417 | 373.6042 | 325.9150 | 220.9566 | 238.6716 | 243.2832 | 0.4657 | 1.3939 |
| Tb927.9.9610 | 139.5144 | 88.0469 | 120.3378 | 75.7356 | 88.0775 | 86.1214 | 0.4654 | 0.6916 |
| Tb927.5.1350 | 780.6161 | 654.4023 | 1088.0547 | 590.8108 | 655.6540 | 582.6096 | 0.4645 | 1.2850 |
| Tb927.3.780 | 69.7572 | 149.9176 | 92.7604 | 88.6032 | 85.6138 | 53.9747 | 0.4643 | 0.4343 |
| Tb927.7.1880 | 365.3948 | 242.7238 | 253.2109 | 207.7213 | 207.8753 | 203.9927 | 0.4642 | 1.1307 |
| Tb927.10.13850 | 66.4354 | 57.1115 | 82.7323 | 57.7208 | 56.3573 | 35.3217 | 0.4640 | 0.4331 |
| Tb927.11.6240 | 186.0192 | 223.6866 | 193.0420 | 102.9415 | 161.0648 | 173.8304 | 0.4639 | 0.7199 |
| Tb927.9.7740 | 382.0036 | 578.2537 | 551.5485 | 391.1778 | 362.7808 | 347.6608 | 0.4639 | 1.3871 |
| Tb927.9.4200 | 398.6125 | 437.8547 | 478.8443 | 299.6334 | 376.9471 | 278.6049 | 0.4634 | 1.3807 |
| Tb927.2.1380 | 93.0096 | 147.5380 | 218.1123 | 103.3092 | 118.8739 | 113.1088 | 0.4630 | 0.5683 |
| Tb927.10.1040 | 106.2967 | 57.1115 | 130.3660 | 78.3091 | 60.9767 | 73.4215 | 0.4611 | 0.4637 |
| Tb927.10.9090 | 455.0826 | 428.3361 | 320.9009 | 270.5892 | 317.5102 | 284.5580 | 0.4602 | 1.3515 |
| Tb927.9.4350 | 604.5623 | 687.7174 | 737.0693 | 463.6045 | 532.1607 | 483.3913 | 0.4597 | 2.3115 |
| Tb927.7.4220 | 269.0634 | 166.5751 | 441.2388 | 207.7213 | 242.3672 | 187.7209 | 0.4591 | 0.5387 |
| Tb927.1.4380 | 225.8804 | 207.0291 | 200.5631 | 119.4857 | 151.8259 | 188.9116 | 0.4590 | 0.8258 |
| Tb927.3.1090 | 186.0192 | 183.2327 | 140.3942 | 126.1034 | 156.1374 | 87.7089 | 0.4581 | 0.6212 |
| Tb927.4.2580 | 89.6878 | 130.8805 | 110.3097 | 75.0003 | 88.6934 | 78.9777 | 0.4573 | 0.6919 |
| Tb927.7.1660 | 498.2656 | 230.8255 | 378.5628 | 263.9715 | 242.3672 | 296.4641 | 0.4572 | 0.7244 |
| Tb927.4.2950 | 102.9749 | 145.1583 | 70.1971 | 75.0003 | 75.1431 | 82.5496 | 0.4560 | 0.5312 |
| Tb927.8.4460 | 378.6819 | 280.7981 | 228.1405 | 198.8977 | 229.7407 | 214.3114 | 0.4558 | 0.9807 |
| Tb927.11.15040 | 43.1830 | 102.3247 | 50.1408 | 49.2649 | 57.5891 | 37.3061 | 0.4541 | 0.3433 |
| Tb927.10.7740 | 644.4235 | 366.4653 | 433.7177 | 358.4571 | 320.8978 | 369.8857 | 0.4537 | 0.9872 |
| Tb927.3.3740 | 53.1483 | 85.6672 | 35.0985 | 49.6325 | 18.7858 | 59.1341 | 0.4537 | 0.2461 |
| Tb927.6.1850 | 305.6029 | 352.1874 | 506.4218 | 246.3244 | 336.6039 | 270.2705 | 0.4522 | 0.8819 |
| Tb927.10.2860 | 186.0192 | 128.5008 | 147.9153 | 143.0152 | 115.1783 | 78.1840 | 0.4514 | 0.5601 |
| Tb927.8.6720 | 16.6089 | 14.2779 | 7.5211 | 4.7794 | 13.8584 | 9.1281 | 0.4509 | 0.1471 |
| Tb927.4.3940 | 209.2716 | 204.6495 | 308.3657 | 133.4563 | 182.9302 | 213.1208 | 0.4509 | 0.6962 |
| Tb927.5.3120 | 312.2465 | 233.2052 | 260.7320 | 192.2801 | 202.6399 | 191.2928 | 0.4508 | 1.2873 |
| Tb927.11.4590 | 475.0132 | 492.5865 | 350.9854 | 338.2364 | 277.4750 | 348.4545 | 0.4505 | 1.2194 |
| Tb927.10.8270 | 93.0096 | 59.4911 | 77.7182 | 51.1031 | 57.8971 | 57.9435 | 0.4504 | 0.5303 |
| Tb927.9.12990 | 966.6353 | 878.0889 | 664.3652 | 531.6195 | 632.2488 | 671.9060 | 0.4480 | 1.4298 |
| Tb927.1.2320 | 305.6029 | 337.9096 | 190.5349 | 181.9859 | 202.0240 | 227.0114 | 0.4474 | 0.7931 |
| Tb927.6.4660 | 19.9306 | 19.0372 | 100.2815 | 45.5884 | 21.2495 | 36.1154 | 0.4464 | 0.1798 |
| Tb927.10.1030 | 102.9749 | 76.1486 | 102.7886 | 65.8090 | 65.5962 | 74.6121 | 0.4464 | 0.6180 |
| Tb927.7.4100 | 594.5970 | 678.1988 | 717.0130 | 513.6047 | 495.8210 | 456.0071 | 0.4451 | 2.2878 |
| Tb927.7.6450 | 1976.4536 | 1715.7239 | 1672.1946 | 1245.2248 | 1292.8302 | 1395.4055 | 0.4451 | 3.4983 |
| Tb927.7.5920 | 441.7955 | 578.2537 | 481.3514 | 410.6632 | 334.1402 | 362.3451 | 0.4444 | 1.4996 |
| Tb927.4.1600 | 53.1483 | 104.7044 | 125.3519 | 58.4561 | 81.3023 | 70.6434 | 0.4436 | 0.4279 |
| Tb927.11.12590 | 269.0634 | 425.9564 | 253.2109 | 288.9716 | 212.8027 | 197.6428 | 0.4435 | 0.7045 |
| Tb927.2.5480 | 109.6184 | 61.8708 | 92.7604 | 48.8972 | 63.4405 | 80.5652 | 0.4435 | 0.4353 |
| Tb927.5.4010 | 139.5144 | 197.5105 | 162.9575 | 144.4858 | 92.3890 | 132.9525 | 0.4429 | 0.6428 |
| Tb927.10.180 | 269.0634 | 152.2973 | 147.9153 | 144.1181 | 130.2685 | 140.4930 | 0.4424 | 0.6529 |
| Tb927.10.5250 | 156.1232 | 185.6123 | 135.3801 | 112.8680 | 115.4863 | 123.4275 | 0.4423 | 0.8723 |
| Tb927.11.7040 | 102.9749 | 166.5751 | 125.3519 | 97.0592 | 103.7837 | 92.0745 | 0.4422 | 0.6890 |

| | | | | | | | | |
|---|---|---|---|---|---|---|---|---|
| Tb927.7.3050 | 269.0634 | 366.4653 | 122.8449 | 179.0447 | 214.0345 | 165.0992 | 0.4420 | 0.4530 |
| Tb927.7.4810 | 36.5395 | 69.0097 | 127.8590 | 65.4414 | 61.5927 | 46.4341 | 0.4417 | 0.3139 |
| Tb927.3.1380 | 1275.5600 | 1665.7514 | 1521.7723 | 1123.1656 | 1052.3108 | 1119.5788 | 0.4414 | 2.6863 |
| Tb927.5.3920 | 1013.1401 | 1001.8305 | 1228.4488 | 784.1939 | 801.0127 | 807.2397 | 0.4406 | 2.7913 |
| Tb927.9.13780 | 1790.4344 | 1377.8144 | 1100.5899 | 1049.2683 | 1073.2523 | 1016.3918 | 0.4403 | 1.4445 |
| Tb927.5.285b | 23.2524 | 35.6947 | 60.1689 | 31.2501 | 24.0211 | 33.7342 | 0.4392 | 0.2817 |
| Tb927.11.5190 | 707.5372 | 961.3765 | 686.9285 | 578.3108 | 553.7181 | 609.5970 | 0.4392 | 1.5997 |
| Tb927.10.15650 | 83.0443 | 35.6947 | 27.5774 | 35.2942 | 44.0388 | 26.5905 | 0.4386 | 0.2611 |
| Tb927.11.11530 | 86.3660 | 118.9822 | 230.6475 | 110.6621 | 104.0916 | 109.1401 | 0.4381 | 0.4371 |
| Tb927.11.7400 | 750.7202 | 797.1810 | 917.5761 | 586.7667 | 649.4947 | 586.5783 | 0.4380 | 2.3729 |
| Tb927.9.14230 | 39.8612 | 21.4168 | 22.5633 | 25.7354 | 21.2495 | 13.8906 | 0.4379 | 0.2326 |
| Tb927.5.740 | 53.1483 | 54.7318 | 57.6619 | 37.8678 | 32.0282 | 52.7841 | 0.4365 | 0.3774 |
| Tb927.3.4920 | 255.7763 | 268.8999 | 260.7320 | 198.5301 | 194.0169 | 188.5147 | 0.4362 | 1.4339 |
| Tb927.11.540 | 89.6878 | 40.4540 | 107.8027 | 49.6325 | 80.0705 | 45.2435 | 0.4360 | 0.3147 |
| Tb927.11.400 | 478.3350 | 559.2165 | 275.7742 | 365.4424 | 279.6307 | 325.4359 | 0.4359 | 0.7088 |
| Tb927.9.7760 | 179.3756 | 285.5574 | 240.6757 | 192.2801 | 159.5250 | 173.8304 | 0.4352 | 0.8726 |
| Tb927.8.4695 | 119.5837 | 242.7238 | 177.9997 | 148.5299 | 123.4933 | 131.3650 | 0.4341 | 0.6118 |
| Tb927.11.7420 | 375.3601 | 523.5219 | 343.4643 | 344.4865 | 311.0430 | 266.3018 | 0.4338 | 0.9801 |
| Tb927.9.4810 | 36.5395 | 23.7964 | 45.1267 | 34.1913 | 20.0176 | 23.8124 | 0.4316 | 0.2650 |
| Tb927.9.6710 | 544.7704 | 761.4863 | 513.9429 | 462.8692 | 404.0479 | 486.1694 | 0.4315 | 1.1918 |
| Tb927.11.13840 | 1408.4308 | 1553.9081 | 1052.9561 | 956.9886 | 873.0761 | 1147.7568 | 0.4312 | 1.3422 |
| Tb927.6.1160 | 53.1483 | 97.5654 | 47.6337 | 43.0149 | 50.1980 | 55.1653 | 0.4303 | 0.3681 |
| Tb927.9.7810 | 39.8612 | 35.6947 | 5.0141 | 19.1177 | 13.2424 | 26.9874 | 0.4296 | 0.1598 |
| Tb927.11.11770 | 109.6184 | 221.3070 | 205.5772 | 144.8534 | 128.4207 | 128.9837 | 0.4288 | 0.6002 |
| Tb927.10.5430 | 209.2716 | 321.2521 | 115.3238 | 159.1917 | 177.3869 | 144.0649 | 0.4279 | 0.4504 |
| Tb927.6.2430 | 355.4295 | 252.2424 | 333.4361 | 240.0743 | 251.9140 | 204.3896 | 0.4279 | 1.0310 |
| Tb927.11.8780 | 395.2907 | 409.2989 | 338.4502 | 281.9863 | 274.3954 | 292.8923 | 0.4277 | 1.6211 |
| Tb927.10.4650 | 239.1675 | 64.2504 | 245.6898 | 138.2358 | 127.1889 | 141.2868 | 0.4272 | 0.3311 |
| Tb927.11.10470 | 770.6508 | 778.1439 | 689.4356 | 560.2960 | 513.9908 | 590.1502 | 0.4269 | 2.3412 |
| Tb927.3.3920 | 56.4701 | 52.3522 | 100.2815 | 69.8532 | 37.5715 | 48.8154 | 0.4266 | 0.3271 |
| Tb927.8.1120 | 76.4007 | 59.4911 | 100.2815 | 52.5737 | 71.7555 | 51.1966 | 0.4259 | 0.4255 |
| Tb927.11.5640 | 700.8936 | 718.6527 | 1093.0688 | 640.8110 | 646.4151 | 586.9752 | 0.4251 | 1.1532 |
| Tb927.9.11970 | 401.9343 | 437.8547 | 448.7599 | 272.7950 | 364.9366 | 323.4515 | 0.4246 | 1.2998 |
| Tb927.2.2540 | 89.6878 | 35.6947 | 47.6337 | 52.9414 | 37.8795 | 36.1154 | 0.4235 | 0.2990 |
| Tb927.10.6240 | 49.8266 | 133.2601 | 167.9716 | 70.9561 | 91.4651 | 101.9964 | 0.4226 | 0.3376 |
| Tb927.10.15230 | 109.6184 | 104.7044 | 80.2252 | 62.1326 | 73.6032 | 83.3433 | 0.4224 | 0.5446 |
| Tb927.9.3820 | 1272.2382 | 1708.5850 | 1569.4061 | 1011.4005 | 1166.2572 | 1225.5439 | 0.4220 | 1.8549 |
| Tb927.7.1490 | 159.4450 | 145.1583 | 223.1264 | 124.2651 | 137.3517 | 132.9525 | 0.4220 | 0.7535 |
| Tb927.8.4800 | 53.1483 | 173.7141 | 62.6760 | 84.1915 | 78.2227 | 55.5622 | 0.4215 | 0.2796 |
| Tb927.7.7070 | 471.6914 | 530.6608 | 461.2951 | 325.7364 | 364.3207 | 404.8105 | 0.4209 | 1.5360 |
| Tb927.9.10580 | 521.5180 | 373.6042 | 621.7455 | 396.3249 | 363.3968 | 372.6638 | 0.4200 | 1.0183 |
| Tb927.10.1540 | 355.4295 | 390.2618 | 320.9009 | 269.4862 | 247.6025 | 280.9861 | 0.4198 | 1.4185 |
| Tb927.9.7000 | 365.3948 | 318.8724 | 340.9572 | 249.6332 | 256.8414 | 257.9675 | 0.4192 | 1.5851 |
| Tb927.10.12700 | 823.7992 | 718.6527 | 829.8297 | 581.6196 | 595.2932 | 594.9127 | 0.4186 | 2.6624 |
| Tb927.9.3800 | 186.0192 | 171.3344 | 258.2250 | 166.1770 | 135.5039 | 159.9398 | 0.4184 | 0.7598 |
| Tb927.10.3500 | 69.7572 | 47.5929 | 112.8167 | 77.5738 | 45.2706 | 49.6091 | 0.4179 | 0.3147 |
| Tb927.9.3840 | 288.9941 | 218.9273 | 353.4924 | 222.0596 | 196.4806 | 225.8207 | 0.4178 | 0.8668 |
| Tb927.1.40 | 484.9785 | 335.5299 | 371.0417 | 307.7216 | 306.7315 | 272.2549 | 0.4176 | 1.1466 |
| Tb927.2.4240 | 186.0192 | 190.3716 | 245.6898 | 137.5005 | 176.4630 | 152.7961 | 0.4173 | 0.8254 |
| Tb927.11.7180 | 1890.0876 | 1844.2248 | 2033.2082 | 1441.1814 | 1563.5300 | 1316.0309 | 0.4166 | 3.1379 |
| Tb927.4.2990 | 212.5933 | 257.0016 | 345.9713 | 207.3536 | 205.1036 | 202.0084 | 0.4158 | 0.8849 |
| Tb927.11.167 | 106.2967 | 280.7981 | 240.6757 | 102.9415 | 206.3354 | 163.9086 | 0.4157 | 0.3657 |
| Tb927.1.5260 | 76.4007 | 30.9354 | 25.0704 | 35.2942 | 35.7237 | 26.1936 | 0.4156 | 0.2401 |
| Tb927.6.1070 | 2547.7982 | 2267.8015 | 2594.7848 | 1737.8736 | 1891.2030 | 1924.0404 | 0.4153 | 3.7729 |
| Tb927.10.15010 | 89.6878 | 19.0372 | 42.6197 | 26.8383 | 31.4123 | 53.5779 | 0.4145 | 0.2008 |
| Tb927.10.7760 | 69.7572 | 190.3716 | 97.7745 | 94.4856 | 82.2262 | 94.4558 | 0.4145 | 0.3752 |
| Tb927.8.4550 | 16.6089 | 7.1389 | 5.0141 | 7.7206 | 6.4672 | 6.7468 | 0.4141 | 0.1227 |
| Tb927.11.11330 | 126.2273 | 216.5477 | 135.3801 | 119.1181 | 121.6455 | 120.6494 | 0.4139 | 0.6180 |
| Tb927.10.14820 | 16.6089 | 11.8982 | 15.0422 | 8.4559 | 8.6230 | 15.4780 | 0.4135 | 0.1582 |
| Tb927.10.8190 | 33.2177 | 9.5186 | 92.7604 | 54.4120 | 23.4052 | 24.2093 | 0.4122 | 0.1478 |
| Tb927.6.3040 | 292.3158 | 356.9467 | 268.2531 | 268.3833 | 190.0134 | 232.5676 | 0.4121 | 0.8668 |
| Tb927.10.7840 | 245.8110 | 207.0291 | 170.4786 | 154.4123 | 146.5906 | 165.0992 | 0.4116 | 0.8731 |
| Tb927.7.350 | 272.3852 | 109.4637 | 177.9997 | 142.6475 | 142.2791 | 132.1587 | 0.4115 | 0.4725 |
| Tb927.8.7530 | 245.8110 | 233.2052 | 318.3939 | 227.9420 | 188.7815 | 183.7522 | 0.4113 | 0.8981 |
| Tb927.1.2000 | 232.5240 | 116.6026 | 107.8027 | 87.1327 | 178.9267 | 75.0090 | 0.4111 | 0.3044 |
| Tb927.5.1150 | 93.0096 | 73.7690 | 152.9293 | 65.8090 | 85.9218 | 89.2964 | 0.4100 | 0.4113 |
| Tb927.11.8990 | 136.1926 | 76.1486 | 203.0701 | 104.7798 | 89.0014 | 119.0619 | 0.4083 | 0.3864 |
| Tb927.4.1640 | 325.5335 | 516.3829 | 157.9434 | 231.9861 | 255.9175 | 266.3018 | 0.4081 | 0.4024 |
| Tb927.4.4070 | 245.8110 | 159.4362 | 142.9012 | 141.9122 | 144.7428 | 122.6338 | 0.4078 | 0.6267 |
| Tb927.5.710 | 59.7919 | 30.9354 | 52.6478 | 36.7648 | 31.7202 | 38.4967 | 0.4078 | 0.3189 |
| Tb927.4.5070 | 285.6723 | 361.7060 | 278.2813 | 252.5744 | 250.9901 | 196.0553 | 0.4068 | 0.9295 |
| Tb927.8.4540 | 26.5742 | 83.2876 | 67.6900 | 58.4561 | 44.3467 | 32.9405 | 0.4066 | 0.2602 |
| Tb927.11.12660 | 484.9785 | 347.4281 | 481.3514 | 332.3541 | 322.7456 | 332.9765 | 0.4062 | 1.2239 |
| Tb927.6.4760 | 279.0287 | 261.7609 | 340.9572 | 182.7212 | 217.1142 | 266.3018 | 0.4060 | 0.8115 |

| | | | | | | | | |
|---|---|---|---|---|---|---|---|---|
| Tb927.10.9950 | 76.4007 | 135.6398 | 150.4223 | 91.5444 | 87.1536 | 98.0276 | 0.4050 | 0.5033 |
| Tb927.5.3940 | 468.3697 | 326.0113 | 418.6754 | 329.4129 | 344.9190 | 238.9176 | 0.4042 | 0.8247 |
| Tb927.5.4210 | 13.2871 | 19.0372 | 10.0282 | 15.4412 | 8.0070 | 8.7312 | 0.4040 | 0.1467 |
| Tb927.10.13150 | 807.1903 | 592.5316 | 493.8866 | 400.3690 | 462.8689 | 563.5597 | 0.4038 | 0.8417 |
| Tb927.11.14040 | 787.2597 | 682.9581 | 704.4778 | 571.6931 | 564.8048 | 503.6319 | 0.4030 | 2.0495 |
| Tb927.6.2750 | 2139.2204 | 2339.1909 | 1995.6026 | 1617.6526 | 1601.7174 | 1681.9478 | 0.4022 | 3.7158 |
| Tb927.11.1820 | 176.0539 | 271.2795 | 293.3235 | 194.4860 | 191.5532 | 178.5929 | 0.4020 | 0.7758 |
| Tb927.10.14990 | 109.6184 | 30.9354 | 57.6619 | 49.2649 | 42.4989 | 55.9591 | 0.4017 | 0.2629 |
| Tb927.5.4110 | 126.2273 | 118.9822 | 97.7745 | 91.1768 | 84.9979 | 82.5496 | 0.4014 | 0.6321 |
| Tb927.4.4170 | 1072.9320 | 1268.3507 | 1291.1248 | 956.6209 | 867.8407 | 934.2391 | 0.4007 | 2.4855 |
| Tb927.6.1750 | 199.3062 | 99.9451 | 115.3238 | 106.9857 | 115.1783 | 88.5027 | 0.3996 | 0.4544 |
| Tb927.6.1720 | 129.5491 | 228.4459 | 177.9997 | 141.5446 | 163.5285 | 103.5839 | 0.3995 | 0.5068 |
| Tb927.11.2830 | 534.8051 | 487.8272 | 493.8866 | 367.2807 | 408.9753 | 371.4731 | 0.3985 | 1.7861 |
| Tb927.2.6220 | 86.3660 | 61.8708 | 57.6619 | 33.8236 | 58.2051 | 63.1028 | 0.3976 | 0.3225 |
| Tb927.6.430 | 302.2811 | 373.6042 | 423.6895 | 304.7805 | 238.6716 | 295.2735 | 0.3971 | 0.9557 |
| Tb927.8.4140 | 302.2811 | 249.8627 | 203.0701 | 199.6330 | 194.0169 | 177.0054 | 0.3957 | 0.8704 |
| Tb927.10.11560 | 79.7225 | 145.1583 | 137.8871 | 94.8533 | 98.8562 | 84.9308 | 0.3954 | 0.5044 |
| Tb927.11.16840 | 352.1077 | 594.9112 | 907.5479 | 421.3250 | 495.2051 | 497.6788 | 0.3952 | 0.5244 |
| Tb927.7.6720 | 558.0575 | 352.1874 | 483.8584 | 337.1335 | 364.0127 | 354.0107 | 0.3950 | 0.9999 |
| Tb927.9.13010 | 3.3218 | 16.6575 | 15.0422 | 6.2500 | 13.8584 | 7.1437 | 0.3940 | 0.1166 |
| Tb927.6.3890 | 391.9690 | 230.8255 | 303.3517 | 203.6772 | 250.3742 | 246.8550 | 0.3930 | 0.7305 |
| Tb927.8.3300 | 465.0479 | 566.3555 | 767.1538 | 462.8692 | 450.8584 | 460.7696 | 0.3927 | 0.9931 |
| Tb927.7.2620 | 212.5933 | 223.6866 | 228.1405 | 180.8830 | 166.9161 | 159.1461 | 0.3924 | 1.0040 |
| Tb927.10.16190 | 3.3218 | 35.6947 | 87.7463 | 36.7648 | 25.2530 | 35.7186 | 0.3923 | 0.1343 |
| Tb927.3.3140 | 39.8612 | 118.9822 | 30.0845 | 47.0590 | 50.1980 | 48.0216 | 0.3922 | 0.2185 |
| Tb927.10.8120 | 936.7394 | 1028.0066 | 879.9705 | 703.6789 | 802.5525 | 662.7779 | 0.3915 | 1.8610 |
| Tb927.7.1560 | 49.8266 | 45.2133 | 67.6900 | 22.7942 | 67.4440 | 33.7342 | 0.3914 | 0.2213 |
| Tb927.11.14480 | 365.3948 | 366.4653 | 338.4502 | 291.5451 | 220.1938 | 304.7985 | 0.3908 | 0.9537 |
| Tb927.10.630 | 292.3158 | 276.0388 | 361.0135 | 236.7655 | 260.2290 | 212.3271 | 0.3905 | 0.9743 |
| Tb927.5.320 | 9.9653 | 47.5929 | 62.6760 | 28.3089 | 28.9486 | 36.1154 | 0.3899 | 0.1878 |
| Tb927.10.2480 | 43.1830 | 52.3522 | 97.7745 | 48.1619 | 66.8280 | 33.3373 | 0.3896 | 0.2592 |
| Tb927.10.15840 | 202.6280 | 114.2230 | 238.1687 | 136.7652 | 152.1339 | 133.3493 | 0.3894 | 0.5012 |
| Tb927.11.11690 | 933.4176 | 1030.3862 | 1062.9843 | 730.8848 | 893.7097 | 688.5747 | 0.3892 | 1.5853 |
| Tb927.11.580 | 93.0096 | 187.9919 | 100.2815 | 114.7063 | 67.1360 | 111.5213 | 0.3882 | 0.3456 |
| Tb927.2.4550 | 96.3314 | 178.4734 | 147.9153 | 126.1034 | 95.1607 | 104.7745 | 0.3882 | 0.4923 |
| Tb927.11.10230 | 242.4893 | 280.7981 | 348.4783 | 243.3832 | 213.4186 | 212.3271 | 0.3880 | 0.9095 |
| Tb927.10.15800 | 119.5837 | 90.4265 | 92.7604 | 61.3973 | 84.6899 | 83.7402 | 0.3879 | 0.4711 |
| Tb927.7.4850 | 83.0443 | 42.8336 | 45.1267 | 44.8531 | 42.8069 | 40.8779 | 0.3878 | 0.3200 |
| Tb927.11.9360 | 541.4486 | 425.9564 | 441.2388 | 358.8248 | 379.1029 | 334.1671 | 0.3868 | 1.3401 |
| Tb927.8.8215 | 418.5431 | 364.0857 | 295.8305 | 273.8980 | 210.0310 | 339.3264 | 0.3867 | 0.6774 |
| Tb927.7.1830 | 621.1711 | 804.3200 | 709.4919 | 563.6049 | 543.2474 | 533.0005 | 0.3859 | 1.7393 |
| Tb927.7.2710 | 2016.3149 | 2029.8370 | 2494.5033 | 1575.0054 | 1655.9190 | 1782.7536 | 0.3847 | 2.2130 |
| Tb927.11.10320 | 312.2465 | 321.2521 | 335.9432 | 271.6921 | 283.6343 | 187.3241 | 0.3845 | 0.7679 |
| Tb927.6.1730 | 96.3314 | 59.4911 | 110.3097 | 47.4266 | 67.7519 | 88.1058 | 0.3845 | 0.3265 |
| Tb927.10.3340 | 358.7512 | 509.2440 | 486.3655 | 366.9130 | 343.0712 | 333.3733 | 0.3841 | 1.1299 |
| Tb927.10.7240 | 999.8530 | 697.2359 | 659.3511 | 633.0904 | 575.8915 | 590.9439 | 0.3829 | 1.0825 |
| Tb927.5.1620 | 335.4988 | 378.3635 | 340.9572 | 290.8098 | 275.3192 | 244.8707 | 0.3815 | 1.1929 |
| Tb927.9.15380 | 531.4833 | 549.6980 | 528.9851 | 421.6926 | 406.2037 | 409.1761 | 0.3811 | 1.9815 |
| Tb927.8.2420 | 395.2907 | 380.7432 | 373.5487 | 329.4129 | 259.3051 | 294.0829 | 0.3803 | 1.1499 |
| Tb927.7.450 | 328.8553 | 456.8918 | 431.2106 | 331.6188 | 335.6801 | 271.8580 | 0.3800 | 0.9590 |
| Tb927.8.5020 | 239.1675 | 418.8175 | 300.8446 | 266.5450 | 203.2558 | 271.0643 | 0.3800 | 0.6228 |
| Tb927.11.2310 | 989.8877 | 1085.1180 | 1464.1105 | 907.3560 | 933.7449 | 883.8362 | 0.3796 | 1.2937 |
| Tb927.7.5080 | 149.4797 | 33.3150 | 67.6900 | 65.8090 | 55.1254 | 69.0559 | 0.3789 | 0.2251 |
| Tb927.9.14420 | 36.5395 | 30.9354 | 42.6197 | 23.5295 | 27.4087 | 33.7342 | 0.3785 | 0.2604 |
| Tb927.1.2260 | 106.2967 | 38.0743 | 25.0704 | 43.7501 | 36.3397 | 48.0216 | 0.3779 | 0.1999 |
| Tb927.10.5570 | 182.6974 | 230.8255 | 213.0983 | 130.5152 | 194.0169 | 159.1461 | 0.3778 | 0.6356 |
| Tb927.7.6230 | 73.0790 | 107.0840 | 105.2956 | 82.7209 | 67.1360 | 71.8340 | 0.3778 | 0.4657 |
| Tb927.4.3340 | 59.7919 | 128.5008 | 165.4645 | 81.6179 | 121.3376 | 71.4371 | 0.3775 | 0.3001 |
| Tb927.11.5130 | 63.1136 | 121.3619 | 87.7463 | 57.7208 | 64.6723 | 89.2964 | 0.3771 | 0.3508 |
| Tb927.6.4540 | 787.2597 | 1270.7303 | 1183.3221 | 840.0764 | 912.4954 | 752.4712 | 0.3755 | 0.9632 |
| Tb927.11.7240 | 122.9055 | 164.1955 | 32.5915 | 78.3091 | 95.7766 | 72.2309 | 0.3746 | 0.2233 |
| Tb927.6.2390 | 106.2967 | 85.6672 | 65.1830 | 88.6032 | 62.2086 | 46.4341 | 0.3736 | 0.3206 |
| Tb927.11.9350 | 295.6376 | 299.8353 | 200.5631 | 230.5155 | 172.1515 | 211.1364 | 0.3728 | 0.6578 |
| Tb927.9.6530 | 89.6878 | 19.0372 | 87.7463 | 57.7208 | 42.8069 | 50.0060 | 0.3725 | 0.2009 |
| Tb927.7.5090 | 176.0539 | 259.3813 | 263.2390 | 191.1771 | 189.0895 | 163.1148 | 0.3723 | 0.7142 |
| Tb927.9.13030 | 279.0287 | 323.6317 | 233.1546 | 188.6036 | 215.5743 | 242.0925 | 0.3723 | 0.7851 |
| Tb927.10.11330 | 252.4546 | 237.9645 | 278.2813 | 155.8829 | 210.6469 | 227.4082 | 0.3722 | 0.7039 |
| Tb927.10.2030 | 930.0958 | 866.1907 | 717.0130 | 626.8404 | 633.1727 | 678.2560 | 0.3717 | 1.6474 |
| Tb927.5.2590 | 1096.1844 | 1101.7756 | 1308.6741 | 869.8559 | 999.0331 | 844.1489 | 0.3711 | 1.7505 |
| Tb927.8.5130 | 46.5048 | 35.6947 | 15.0422 | 32.3531 | 34.1839 | 7.9375 | 0.3709 | 0.1377 |
| Tb927.8.3720 | 9.9653 | 9.5186 | 32.5915 | 19.4854 | 16.3221 | 4.7625 | 0.3700 | 0.1105 |
| Tb927.11.2300 | 43.1830 | 30.9354 | 157.9434 | 55.8825 | 59.4369 | 65.0872 | 0.3698 | 0.1827 |
| Tb927.3.3890 | 1584.4847 | 1537.2506 | 1451.5753 | 1237.8719 | 1217.0712 | 1082.6696 | 0.3691 | 2.6147 |
| Tb927.11.11490 | 368.7166 | 435.4750 | 313.3798 | 267.6480 | 291.3333 | 307.5766 | 0.3686 | 0.9802 |

| | | | | | | | | |
|---|---|---|---|---|---|---|---|---|
| Tb927.10.9960 | 391.9690 | 444.9936 | 335.9432 | 287.1333 | 277.4750 | 345.2795 | 0.3677 | 0.9417 |
| Tb927.5.3840 | 388.6472 | 371.2246 | 343.4643 | 233.4567 | 356.3136 | 263.9206 | 0.3676 | 0.7469 |
| Tb927.10.14920 | 8334.3229 | 7093.7213 | 8050.1004 | 5900.3878 | 6049.6322 | 6249.5594 | 0.3667 | 3.7167 |
| Tb927.7.1000 | 448.4391 | 544.9387 | 619.2385 | 475.0016 | 385.2622 | 396.0793 | 0.3652 | 1.0166 |
| Tb927.11.2180 | 152.8015 | 104.7044 | 233.1546 | 112.8680 | 125.3411 | 143.2712 | 0.3635 | 0.3986 |
| Tb927.10.10540 | 6.6435 | 7.1389 | 7.5211 | 2.2059 | 6.4672 | 7.9375 | 0.3629 | 0.0886 |
| Tb927.2.2430 | 33.2177 | 157.0566 | 75.2112 | 80.5150 | 65.5962 | 62.7059 | 0.3625 | 0.2156 |
| Tb927.10.15200 | 36.5395 | 23.7964 | 35.0985 | 17.2795 | 25.5610 | 30.9561 | 0.3619 | 0.2052 |
| Tb927.10.9810 | 913.4870 | 799.5607 | 935.1253 | 758.4585 | 671.9760 | 628.2500 | 0.3617 | 1.5839 |
| Tb927.11.3200 | 116.2620 | 38.0743 | 135.3801 | 74.2650 | 98.5483 | 51.5935 | 0.3610 | 0.2219 |
| Tb927.10.13320 | 328.8553 | 223.6866 | 190.5349 | 225.0008 | 162.6047 | 187.3241 | 0.3610 | 0.5336 |
| Tb927.3.2770 | 574.6663 | 704.3749 | 849.8860 | 529.0459 | 542.3235 | 592.1345 | 0.3607 | 1.1001 |
| Tb927.11.15010 | 458.4044 | 425.9564 | 436.2247 | 294.1187 | 365.2445 | 367.9013 | 0.3604 | 1.1026 |
| Tb927.3.5160 | 2076.1067 | 2560.4978 | 2324.0246 | 1782.7267 | 1870.8774 | 1777.5942 | 0.3603 | 2.5499 |
| Tb927.1.3860 | 754.0420 | 637.7448 | 684.4215 | 575.0020 | 481.0388 | 559.5910 | 0.3589 | 1.4284 |
| Tb927.3.5200 | 176.0539 | 316.4928 | 303.3517 | 220.2213 | 211.5708 | 193.6740 | 0.3582 | 0.5847 |
| Tb927.5.3580 | 73.0790 | 142.7787 | 92.7604 | 93.7503 | 87.4616 | 61.5153 | 0.3579 | 0.3372 |
| Tb927.4.180 | 136.1926 | 230.8255 | 72.7041 | 138.6034 | 81.6103 | 123.8244 | 0.3577 | 0.2672 |
| Tb927.6.3760 | 544.7704 | 666.3006 | 458.7880 | 384.9278 | 391.4214 | 528.2380 | 0.3577 | 0.7651 |
| Tb927.10.1740 | 421.8649 | 542.5590 | 576.6188 | 419.1191 | 407.1276 | 382.5856 | 0.3568 | 1.1463 |
| Tb927.4.1850 | 116.2620 | 95.1858 | 223.1264 | 118.0151 | 103.7837 | 118.6650 | 0.3562 | 0.3486 |
| Tb927.10.10500 | 3.3218 | 2.3796 | 7.5211 | 1.4706 | 3.3876 | 5.5562 | 0.3562 | 0.0674 |
| Tb927.8.7050 | 408.5778 | 278.4184 | 373.5487 | 308.8246 | 269.7759 | 246.8550 | 0.3553 | 0.7695 |
| Tb927.11.15560 | 169.4103 | 204.6495 | 175.4927 | 134.1916 | 155.5215 | 141.2868 | 0.3548 | 0.7121 |
| Tb927.7.7190 | 195.9845 | 47.5929 | 32.5915 | 50.0002 | 67.4440 | 96.0433 | 0.3548 | 0.1573 |
| Tb927.4.1980 | 611.2058 | 435.4750 | 676.9004 | 433.4574 | 472.4158 | 439.7353 | 0.3544 | 0.8934 |
| Tb927.1.4450 | 6.6435 | 57.1115 | 10.0282 | 13.9706 | 19.4017 | 25.3999 | 0.3541 | 0.1099 |
| Tb927.2.1080 | 641.1018 | 713.8935 | 839.8579 | 500.7370 | 542.3235 | 677.8591 | 0.3539 | 0.9763 |
| Tb927.8.2140 | 255.7763 | 295.0760 | 273.2672 | 212.5007 | 166.3002 | 267.8893 | 0.3535 | 0.5997 |
| Tb927.11.3140 | 53.1483 | 57.1115 | 37.6056 | 38.6031 | 58.5130 | 18.2562 | 0.3534 | 0.1862 |
| Tb927.7.2790 | 697.5719 | 547.3183 | 614.2244 | 461.0310 | 499.5166 | 488.9476 | 0.3534 | 1.4193 |
| Tb927.3.4340 | 345.4642 | 145.1583 | 135.3801 | 149.6329 | 169.6878 | 166.2898 | 0.3534 | 0.3281 |
| Tb927.8.5620 | 169.4103 | 45.2133 | 97.7745 | 68.7502 | 67.7519 | 105.5682 | 0.3533 | 0.2271 |
| Tb927.3.890 | 411.8996 | 323.6317 | 255.7179 | 217.2802 | 287.0218 | 267.8893 | 0.3530 | 0.6395 |
| Tb927.1.1700 | 342.1424 | 583.0130 | 531.4922 | 347.7953 | 437.6159 | 360.3607 | 0.3527 | 0.6704 |
| Tb927.11.11470 | 202.6280 | 157.0566 | 230.6475 | 178.3094 | 138.5835 | 144.8587 | 0.3523 | 0.5789 |
| Tb927.7.1510 | 166.0885 | 161.8158 | 220.6194 | 133.4563 | 132.7322 | 164.7023 | 0.3521 | 0.5890 |
| Tb927.11.6390 | 335.4988 | 435.4750 | 288.3094 | 295.9569 | 281.4785 | 254.3956 | 0.3514 | 0.7722 |
| Tb927.11.14410 | 6.6435 | 11.8982 | 5.0141 | 7.7206 | 7.6991 | 3.1750 | 0.3506 | 0.0906 |
| Tb927.2.940 | 252.4546 | 185.6123 | 185.5208 | 158.4564 | 149.9782 | 177.4022 | 0.3506 | 0.6627 |
| Tb927.5.4220 | 9.9653 | 11.8982 | 17.5493 | 12.1324 | 9.5469 | 9.5250 | 0.3505 | 0.1294 |
| Tb927.3.4130 | 56.4701 | 71.3893 | 62.6760 | 52.2061 | 37.8795 | 60.3247 | 0.3498 | 0.3047 |
| Tb927.10.470 | 2428.2144 | 2189.2733 | 1897.8281 | 1676.1087 | 1797.5821 | 1631.9418 | 0.3496 | 1.9499 |
| Tb927.9.1680 | 139.5144 | 145.1583 | 260.7320 | 152.9417 | 157.6772 | 119.0619 | 0.3490 | 0.4062 |
| Tb927.10.10090 | 156.1232 | 280.7981 | 165.4645 | 145.5887 | 195.5567 | 134.1431 | 0.3484 | 0.4113 |
| Tb927.8.3610 | 285.6723 | 430.7157 | 323.4080 | 291.1775 | 252.5300 | 277.4142 | 0.3482 | 0.7654 |
| Tb927.11.5660 | 205.9498 | 299.8353 | 130.3660 | 135.2946 | 212.4947 | 152.3992 | 0.3482 | 0.3518 |
| Tb927.10.3560 | 33.2177 | 80.9079 | 82.7323 | 50.3678 | 48.3502 | 58.3403 | 0.3476 | 0.2690 |
| Tb927.9.4900 | 2112.6462 | 1865.6416 | 2228.7572 | 1603.3143 | 1626.6624 | 1647.0230 | 0.3470 | 2.6288 |
| Tb927.10.16125 | 129.5491 | 199.8902 | 147.9153 | 127.9416 | 117.6420 | 132.5556 | 0.3469 | 0.5443 |
| Tb927.7.6340 | 740.7549 | 616.3280 | 491.3795 | 548.8989 | 467.1804 | 433.3853 | 0.3462 | 0.8396 |
| Tb927.11.9760 | 152.8015 | 202.2698 | 205.5772 | 133.4563 | 138.2755 | 172.2429 | 0.3456 | 0.5805 |
| Tb927.1.700 | 272.3852 | 192.7512 | 162.9575 | 134.1916 | 212.4947 | 144.4618 | 0.3454 | 0.4226 |
| Tb927.11.5150 | 2441.5015 | 2531.9421 | 2286.4191 | 1813.9768 | 1867.4898 | 2035.5617 | 0.3448 | 2.8458 |
| Tb927.3.4860 | 9.9653 | 40.4540 | 17.5493 | 14.3383 | 18.4778 | 21.8280 | 0.3447 | 0.1399 |
| Tb927.8.5050 | 79.7225 | 61.8708 | 27.5774 | 54.4120 | 40.9591 | 36.5123 | 0.3445 | 0.2197 |
| Tb927.10.13710 | 428.5084 | 266.5202 | 428.7036 | 306.9863 | 315.9704 | 259.1581 | 0.3440 | 0.6300 |
| Tb927.1.3010 | 215.9151 | 249.8627 | 270.7602 | 189.3389 | 188.4736 | 205.1833 | 0.3439 | 0.8389 |
| Tb927.6.3860 | 219.2369 | 209.4087 | 120.3378 | 152.5741 | 132.7322 | 145.6524 | 0.3437 | 0.4687 |
| Tb927.11.12960 | 142.8361 | 183.2327 | 218.1123 | 175.0006 | 149.0543 | 106.7588 | 0.3430 | 0.4318 |
| Tb927.8.2460 | 182.6974 | 211.7884 | 255.7179 | 141.5446 | 191.5532 | 181.7678 | 0.3420 | 0.5780 |
| Tb927.1.3040 | 172.7321 | 114.2230 | 208.0842 | 143.3828 | 128.1128 | 118.2682 | 0.3413 | 0.4501 |
| Tb927.3.4800 | 677.6412 | 837.6350 | 556.5625 | 534.9283 | 560.8013 | 541.7317 | 0.3407 | 0.9761 |
| Tb927.8.1570 | 93.0096 | 99.9451 | 97.7745 | 70.2208 | 77.6068 | 82.5496 | 0.3385 | 0.4540 |
| Tb927.4.3350 | 272.3852 | 318.8724 | 343.4643 | 230.5155 | 249.4503 | 263.1268 | 0.3371 | 0.8986 |
| Tb927.10.2060 | 142.8361 | 168.9548 | 82.7323 | 87.8679 | 103.7837 | 120.6494 | 0.3362 | 0.3507 |
| Tb927.9.9310 | 1607.7371 | 1427.7869 | 1985.5744 | 1202.2100 | 1406.1607 | 1371.5931 | 0.3354 | 1.2115 |
| Tb927.11.7170 | 53.1483 | 30.9354 | 27.5774 | 25.7354 | 24.6371 | 36.9092 | 0.3351 | 0.1989 |
| Tb927.8.5910 | 448.4391 | 392.6414 | 330.9291 | 352.9424 | 304.8837 | 268.2862 | 0.3348 | 0.7637 |
| Tb927.8.1740 | 212.5933 | 183.2327 | 132.8730 | 133.4563 | 146.8985 | 136.9212 | 0.3325 | 0.5336 |
| Tb927.10.16100 | 245.8110 | 249.8627 | 373.5487 | 223.8978 | 254.0698 | 214.3114 | 0.3320 | 0.6028 |
| Tb927.4.4410 | 514.8745 | 356.9467 | 709.4919 | 437.8691 | 427.1452 | 391.3168 | 0.3313 | 0.5409 |
| Tb927.2.2160 | 597.9187 | 571.1148 | 564.0837 | 520.5900 | 382.1825 | 475.4539 | 0.3301 | 0.9480 |
| Tb927.8.860 | 1222.4116 | 978.0340 | 912.5620 | 846.3264 | 896.4813 | 727.4682 | 0.3295 | 1.0759 |

| | | | | | | | | |
|---|---|---|---|---|---|---|---|---|
| Tb927.7.4210 | 431.8302 | 673.4395 | 589.1540 | 506.9870 | 458.5574 | 388.1418 | 0.3295 | 0.7071 |
| Tb927.9.5710 | 199.3062 | 190.3716 | 361.0135 | 193.7507 | 200.7921 | 205.1833 | 0.3281 | 0.4331 |
| Tb927.8.6580 | 73.0790 | 69.0097 | 42.6197 | 46.3237 | 58.2051 | 41.6717 | 0.3278 | 0.2691 |
| Tb927.10.9910 | 564.7010 | 511.6236 | 343.4643 | 372.7954 | 388.0338 | 366.7107 | 0.3278 | 0.7015 |
| Tb927.4.3120 | 388.6472 | 323.6317 | 293.3235 | 272.0598 | 254.0698 | 271.4611 | 0.3273 | 0.8798 |
| Tb927.5.4280 | 282.3505 | 361.7060 | 396.1121 | 301.8393 | 254.6857 | 277.0174 | 0.3271 | 0.7719 |
| Tb927.10.12720 | 53.1483 | 30.9354 | 42.6197 | 43.7501 | 27.7167 | 28.5749 | 0.3269 | 0.2087 |
| Tb927.9.3460 | 59.7919 | 159.4362 | 87.7463 | 88.2356 | 75.1431 | 84.1371 | 0.3265 | 0.2711 |
| Tb927.5.3960 | 1521.3710 | 1732.3814 | 1326.2233 | 1245.9601 | 1118.8309 | 1291.4248 | 0.3257 | 1.3830 |
| Tb927.3.5620 | 136.1926 | 318.8724 | 318.3939 | 187.8683 | 181.0825 | 252.4112 | 0.3254 | 0.3353 |
| Tb927.7.3510 | 292.3158 | 218.9273 | 518.9570 | 242.6479 | 300.8802 | 279.7955 | 0.3247 | 0.3686 |
| Tb927.4.820 | 112.9402 | 104.7044 | 65.1830 | 81.2503 | 86.2297 | 57.1497 | 0.3241 | 0.3032 |
| Tb927.10.2760 | 455.0826 | 544.9387 | 431.2106 | 398.8984 | 392.0374 | 354.4076 | 0.3239 | 1.0130 |
| Tb927.11.7860 | 1298.8124 | 1280.2489 | 1148.2236 | 929.0473 | 1066.7851 | 980.2763 | 0.3232 | 1.7810 |
| Tb927.10.8020 | 232.5240 | 264.1406 | 446.2528 | 190.8095 | 254.0698 | 311.1484 | 0.3230 | 0.3760 |
| Tb927.9.7720 | 1624.3459 | 1513.4541 | 1524.2794 | 1269.8573 | 1240.4764 | 1212.0502 | 0.3228 | 2.8087 |
| Tb927.6.4350 | 265.7417 | 187.9919 | 243.1827 | 213.2360 | 186.6258 | 154.7805 | 0.3227 | 0.5361 |
| Tb927.11.11050 | 6.6435 | 14.2779 | 25.0704 | 8.0883 | 12.3185 | 17.0655 | 0.3226 | 0.1089 |
| Tb927.3.5220 | 322.2118 | 245.1034 | 265.7461 | 227.2067 | 234.6681 | 200.4209 | 0.3224 | 0.7287 |
| Tb927.10.8990 | 275.7070 | 309.3538 | 280.7883 | 192.6477 | 250.6822 | 250.4269 | 0.3217 | 0.6883 |
| Tb927.4.1720 | 421.8649 | 371.2246 | 391.0980 | 324.6335 | 320.8978 | 300.4329 | 0.3198 | 1.0884 |
| Tb927.10.13680 | 43.1830 | 28.5557 | 60.1689 | 29.0442 | 51.7378 | 24.6061 | 0.3194 | 0.1725 |
| Tb927.10.13400 | 89.6878 | 135.6398 | 47.6337 | 77.5738 | 33.8760 | 107.9495 | 0.3185 | 0.1680 |
| Tb927.11.12380 | 647.7453 | 511.6236 | 591.6611 | 450.3692 | 437.9239 | 511.9662 | 0.3184 | 1.0392 |
| Tb927.3.4430 | 355.4295 | 416.4378 | 458.7880 | 330.1482 | 355.3897 | 304.7985 | 0.3183 | 0.8984 |
| Tb927.11.5820 | 16.6089 | 16.6575 | 7.5211 | 12.5000 | 14.7822 | 5.1593 | 0.3175 | 0.0993 |
| Tb927.11.13350 | 285.6723 | 271.2795 | 145.4082 | 185.2948 | 193.0930 | 183.3553 | 0.3168 | 0.4211 |
| Tb927.2.680 | 3.3218 | 4.7593 | 20.0563 | 3.6765 | 11.7026 | 7.5406 | 0.3166 | 0.0754 |
| Tb927.11.11790 | 458.4044 | 287.9370 | 213.0983 | 215.4419 | 249.1424 | 301.6235 | 0.3164 | 0.3796 |
| Tb927.1.4920 | 26.5742 | 118.9822 | 57.6619 | 43.0149 | 53.2777 | 69.0559 | 0.3161 | 0.1680 |
| Tb927.10.6230 | 793.9032 | 621.0873 | 674.3933 | 552.5754 | 616.5426 | 503.6319 | 0.3157 | 1.0085 |
| Tb927.11.5340 | 66.4354 | 176.0937 | 125.3519 | 123.5298 | 67.4440 | 107.5526 | 0.3147 | 0.2365 |
| Tb927.9.8510 | 186.0192 | 287.9370 | 235.6616 | 179.0447 | 215.2664 | 180.1803 | 0.3134 | 0.5393 |
| Tb927.11.13560 | 398.6125 | 264.1406 | 223.1264 | 229.0449 | 271.0078 | 207.9615 | 0.3133 | 0.4581 |
| Tb927.2.6070 | 425.1867 | 547.3183 | 448.7599 | 369.8542 | 391.1135 | 386.9512 | 0.3133 | 0.9961 |
| Tb927.11.10530 | 192.6627 | 49.9725 | 35.0985 | 75.0003 | 71.4475 | 74.2153 | 0.3130 | 0.1482 |
| Tb927.2.1860 | 3736.9921 | 3360.0585 | 3479.7694 | 2843.7597 | 2849.5849 | 2817.4015 | 0.3119 | 3.5098 |
| Tb927.4.3860 | 19.9306 | 30.9354 | 25.0704 | 22.4265 | 29.5645 | 9.5250 | 0.3105 | 0.1262 |
| Tb927.11.16180 | 1069.6102 | 756.7271 | 794.7312 | 771.6938 | 710.7794 | 624.2813 | 0.3101 | 0.8311 |
| Tb927.10.14950 | 2049.5326 | 1884.6787 | 2098.3912 | 1554.7847 | 1653.1473 | 1654.9605 | 0.3101 | 2.5084 |
| Tb927.10.5770 | 594.5970 | 613.9484 | 699.4637 | 539.7077 | 527.2333 | 475.0570 | 0.3093 | 1.1887 |
| Tb927.10.14450 | 411.8996 | 383.1228 | 423.6895 | 293.7510 | 347.3827 | 341.7077 | 0.3091 | 0.9254 |
| Tb927.10.12540 | 876.9475 | 771.0049 | 1015.3506 | 702.9436 | 692.3016 | 754.4556 | 0.3090 | 1.1716 |
| Tb927.11.1080 | 146.1579 | 88.0469 | 102.7886 | 75.3679 | 119.4898 | 75.0090 | 0.3072 | 0.2849 |
| Tb927.11.3450 | 664.3542 | 540.1794 | 606.7033 | 489.3399 | 484.1184 | 486.1694 | 0.3063 | 1.2377 |
| Tb927.4.3680 | 109.6184 | 161.8158 | 115.3238 | 103.3092 | 94.5448 | 117.0775 | 0.3061 | 0.3956 |
| Tb927.6.1760 | 93.0096 | 54.7318 | 75.2112 | 75.3679 | 67.4440 | 36.1154 | 0.3059 | 0.2142 |
| Tb927.8.1270 | 116.2620 | 145.1583 | 300.8446 | 149.6329 | 172.4595 | 134.9368 | 0.3055 | 0.2722 |
| Tb927.1.1400 | 3.3218 | 26.1761 | 45.1267 | 20.2207 | 16.0141 | 25.3999 | 0.3049 | 0.1042 |
| Tb927.3.1860 | 2693.9561 | 2013.1795 | 2431.8273 | 1997.4333 | 1956.7992 | 1818.8690 | 0.3041 | 1.3403 |
| Tb927.11.3970 | 554.7357 | 409.2989 | 393.6050 | 406.9867 | 355.6977 | 331.7858 | 0.3036 | 0.6860 |
| Tb927.8.1010 | 431.8302 | 333.1503 | 376.0558 | 312.5011 | 320.5899 | 286.9392 | 0.3034 | 0.8320 |
| Tb927.4.2330 | 86.3660 | 104.7044 | 80.2252 | 80.5150 | 73.2953 | 66.6747 | 0.3028 | 0.3521 |
| Tb927.7.7330 | 162.7668 | 168.9548 | 195.5490 | 141.5446 | 128.1128 | 159.1461 | 0.3026 | 0.5222 |
| Tb927.7.5160 | 172.7321 | 342.6689 | 180.5068 | 194.1183 | 169.0719 | 204.3896 | 0.3023 | 0.3474 |
| Tb927.10.4950 | 46.5048 | 66.6301 | 12.5352 | 22.4265 | 40.9591 | 38.4967 | 0.3020 | 0.1295 |
| Tb927.11.3510 | 876.9475 | 790.0421 | 802.2523 | 668.7523 | 647.9549 | 682.2247 | 0.3018 | 1.6377 |
| Tb927.1.2200 | 577.9881 | 471.1697 | 539.0133 | 436.0309 | 407.4355 | 441.3228 | 0.3014 | 1.0693 |
| Tb927.6.1610 | 83.0443 | 164.1955 | 160.4505 | 108.4563 | 103.7837 | 122.2369 | 0.3012 | 0.3329 |
| Tb927.1.760 | 382.0036 | 349.8078 | 443.7458 | 337.8688 | 314.7385 | 302.0204 | 0.3005 | 0.8431 |
| Tb927.7.5300 | 239.1675 | 228.4459 | 137.8871 | 157.7211 | 187.8576 | 144.0649 | 0.3004 | 0.3929 |
| Tb927.9.4920 | 76.4007 | 111.8433 | 110.3097 | 93.7503 | 84.9979 | 65.4840 | 0.3001 | 0.3176 |
| Tb927.10.11980 | 607.8841 | 832.8757 | 804.7593 | 591.9138 | 687.3742 | 550.8597 | 0.2994 | 0.8048 |
| Tb927.6.910 | 249.1328 | 128.5008 | 200.5631 | 150.3682 | 185.3939 | 130.5712 | 0.2994 | 0.3456 |
| Tb927.10.4460 | 43.1830 | 66.6301 | 25.0704 | 27.2060 | 47.7343 | 34.9248 | 0.2991 | 0.1645 |
| Tb927.6.3770 | 219.2369 | 154.6769 | 183.0138 | 134.9269 | 159.5250 | 155.1773 | 0.2988 | 0.5002 |
| Tb927.9.15020 | 46.5048 | 59.4911 | 65.1830 | 41.1766 | 59.4369 | 39.2904 | 0.2980 | 0.2298 |
| Tb927.4.1840 | 136.1926 | 83.2876 | 203.0701 | 108.4563 | 123.4933 | 111.5213 | 0.2976 | 0.2812 |
| Tb927.9.13330 | 182.6974 | 88.0469 | 7.5211 | 42.6472 | 86.8457 | 95.6464 | 0.2964 | 0.0983 |
| Tb927.11.12370 | 159.4450 | 199.8902 | 458.7880 | 242.6479 | 198.6364 | 227.8051 | 0.2954 | 0.2521 |
| Tb927.7.3025 | 73.0790 | 21.4168 | 10.0282 | 23.5295 | 29.5645 | 30.1623 | 0.2949 | 0.1096 |
| Tb927.10.5280 | 391.9690 | 316.4928 | 290.8165 | 244.1185 | 256.8414 | 310.3547 | 0.2945 | 0.6060 |
| Tb927.10.11180 | 19.9306 | 19.0372 | 55.1548 | 30.5148 | 23.0973 | 23.8124 | 0.2943 | 0.1362 |
| Tb927.6.3520 | 36.5395 | 88.0469 | 52.6478 | 44.4854 | 44.9626 | 57.1497 | 0.2937 | 0.2040 |

| | | | | | | | | |
|---|---|---|---|---|---|---|---|---|
| Tb927.7.5740 | 99.6531 | 152.2973 | 175.4927 | 133.8240 | 108.0951 | 109.9338 | 0.2932 | 0.3566 |
| Tb927.8.7280 | 295.6376 | 299.8353 | 305.8587 | 248.1626 | 212.4947 | 275.8267 | 0.2931 | 0.6575 |
| Tb927.11.1340 | 508.2309 | 530.6608 | 651.8300 | 439.3397 | 491.2016 | 453.2290 | 0.2919 | 0.9110 |
| Tb927.8.1860 | 1189.1939 | 1037.5252 | 1436.5330 | 1042.2830 | 1017.2030 | 933.0485 | 0.2917 | 0.9908 |
| Tb927.9.2240 | 69.7572 | 126.1212 | 87.7463 | 68.7502 | 69.5997 | 95.6464 | 0.2912 | 0.2695 |
| Tb927.10.3030 | 308.9247 | 425.9564 | 366.0276 | 291.1775 | 287.3298 | 326.2296 | 0.2907 | 0.6986 |
| Tb927.6.160 | 594.5970 | 1073.2198 | 737.0693 | 687.5023 | 682.4468 | 602.4532 | 0.2903 | 0.5344 |
| Tb927.11.5240 | 674.3195 | 547.3183 | 619.2385 | 518.3841 | 451.4743 | 533.0005 | 0.2891 | 0.9318 |
| Tb927.1.2990 | 33.2177 | 71.3893 | 37.6056 | 36.7648 | 40.6512 | 40.4810 | 0.2884 | 0.1899 |
| Tb927.9.12490 | 219.2369 | 414.0582 | 446.2528 | 308.0893 | 303.3439 | 277.8111 | 0.2881 | 0.3959 |
| Tb927.10.9390 | 96.3314 | 130.8805 | 80.2252 | 59.5590 | 90.2333 | 102.7901 | 0.2875 | 0.2537 |
| Tb927.11.13580 | 99.6531 | 30.9354 | 25.0704 | 34.9266 | 40.9591 | 49.2123 | 0.2873 | 0.1360 |
| Tb927.2.170 | 46.5048 | 9.5186 | 25.0704 | 6.6177 | 28.6406 | 30.1623 | 0.2868 | 0.0904 |
| Tb927.2.3420 | 156.1232 | 116.6026 | 127.8590 | 112.1327 | 117.0261 | 96.8370 | 0.2867 | 0.4021 |
| Tb927.11.2880 | 192.6627 | 190.3716 | 333.4361 | 213.2360 | 211.2629 | 165.0992 | 0.2849 | 0.3524 |
| Tb927.11.5000 | 727.4678 | 630.6059 | 732.0552 | 543.3842 | 621.1621 | 548.0816 | 0.2847 | 1.0546 |
| Tb927.1.4050 | 697.5719 | 701.9952 | 549.0414 | 526.4724 | 546.6350 | 525.8567 | 0.2830 | 0.9650 |
| Tb927.10.6960 | 744.0767 | 468.7900 | 448.7599 | 425.7367 | 480.7308 | 452.8321 | 0.2822 | 0.5144 |
| Tb927.8.4390 | 574.6663 | 566.3555 | 213.0983 | 348.8982 | 359.0853 | 404.0167 | 0.2818 | 0.2770 |
| Tb927.6.2790 | 19.9306 | 19.0372 | 45.1267 | 19.4854 | 16.9380 | 33.3373 | 0.2818 | 0.1207 |
| Tb927.11.6990 | 86.3660 | 30.9354 | 55.1548 | 42.6472 | 49.2741 | 47.6248 | 0.2814 | 0.1837 |
| Tb927.9.8180 | 189.3409 | 173.7141 | 258.2250 | 174.6329 | 195.8647 | 141.2868 | 0.2808 | 0.3932 |
| Tb927.10.2000 | 405.2560 | 359.3264 | 426.1965 | 302.2069 | 339.0677 | 337.7389 | 0.2807 | 0.8085 |
| Tb927.1.1890 | 807.1903 | 1251.6932 | 1276.0826 | 904.0472 | 851.8266 | 997.7388 | 0.2805 | 0.6318 |
| Tb927.4.2080 | 63.1136 | 52.3522 | 67.6900 | 48.8972 | 47.4264 | 54.3716 | 0.2788 | 0.2545 |
| Tb927.2.4460 | 322.2118 | 404.5396 | 238.1687 | 251.4714 | 290.1015 | 254.3956 | 0.2785 | 0.4588 |
| Tb927.10.7400 | 1511.4057 | 1175.5446 | 1198.3644 | 1033.8271 | 1089.2664 | 1070.7634 | 0.2783 | 1.1313 |
| Tb927.3.4770 | 232.5240 | 126.1212 | 293.3235 | 173.8977 | 199.2523 | 163.1148 | 0.2782 | 0.2910 |
| Tb927.9.3030 | 199.3062 | 128.5008 | 180.5068 | 147.4270 | 122.2615 | 147.2399 | 0.2776 | 0.3872 |
| Tb927.3.2480 | 106.2967 | 123.7415 | 80.2252 | 80.1473 | 89.3094 | 86.5183 | 0.2776 | 0.3254 |
| Tb927.10.10520 | 3.3218 | 7.1389 | 5.0141 | 4.4118 | 4.6195 | 3.9687 | 0.2772 | 0.0613 |
| Tb927.10.11410 | 704.2154 | 647.2634 | 594.1681 | 516.1782 | 490.2777 | 596.8970 | 0.2768 | 0.8827 |
| Tb927.5.500 | 79.7225 | 116.6026 | 35.0985 | 55.8825 | 74.2192 | 61.1184 | 0.2763 | 0.1741 |
| Tb927.11.14730 | 172.7321 | 187.9919 | 198.0560 | 158.0888 | 122.5694 | 182.1647 | 0.2762 | 0.3959 |
| Tb927.2.2970 | 169.4103 | 154.6769 | 137.8871 | 117.6475 | 130.2685 | 132.1587 | 0.2761 | 0.4522 |
| Tb927.9.8240 | 46.5048 | 99.9451 | 82.7323 | 54.7796 | 68.6758 | 68.2622 | 0.2760 | 0.2270 |
| Tb927.4.2870 | 521.5180 | 433.0954 | 328.4220 | 383.0895 | 330.1367 | 342.5014 | 0.2753 | 0.5459 |
| Tb927.3.4420 | 219.2369 | 159.4362 | 255.7179 | 149.6329 | 173.0754 | 201.2146 | 0.2737 | 0.3780 |
| Tb927.11.16420 | 212.5933 | 264.1406 | 308.3657 | 179.4124 | 237.1318 | 235.7426 | 0.2736 | 0.4430 |
| Tb927.9.14170 | 378.6819 | 459.2715 | 371.0417 | 284.9274 | 346.1508 | 371.4731 | 0.2731 | 0.6019 |
| Tb927.7.5870 | 162.7668 | 211.7884 | 95.2675 | 122.7945 | 164.4524 | 101.5995 | 0.2724 | 0.2398 |
| Tb927.10.1990 | 362.0730 | 314.1131 | 355.9995 | 302.2069 | 294.7209 | 255.9831 | 0.2717 | 0.6831 |
| Tb927.11.2130 | 322.2118 | 483.0679 | 398.6191 | 347.4277 | 318.1261 | 338.1358 | 0.2705 | 0.5985 |
| Tb927.7.7430 | 23.2524 | 23.7964 | 2.5070 | 12.8677 | 17.8619 | 9.9218 | 0.2705 | 0.0822 |
| Tb927.11.2720 | 219.2369 | 266.5202 | 162.9575 | 160.2947 | 193.0930 | 184.9428 | 0.2698 | 0.3959 |
| Tb927.9.15905 | 39.8612 | 64.2504 | 45.1267 | 21.6913 | 52.0458 | 50.7997 | 0.2692 | 0.1438 |
| Tb927.8.2870 | 29.8959 | 45.2133 | 27.5774 | 20.2207 | 31.4123 | 34.1311 | 0.2687 | 0.1454 |
| Tb927.6.1540 | 93.0096 | 140.3990 | 195.5490 | 120.2210 | 108.4031 | 130.5712 | 0.2685 | 0.2837 |
| Tb927.8.7800 | 2049.5326 | 1841.8451 | 1759.9410 | 1518.7552 | 1555.5229 | 1609.3201 | 0.2684 | 1.7202 |
| Tb927.10.10590 | 3.3218 | 2.3796 | 2.5070 | 2.2059 | 2.1557 | 2.3812 | 0.2682 | 0.0435 |
| Tb927.8.4930 | 86.3660 | 78.5283 | 147.9153 | 86.7650 | 69.5997 | 104.7745 | 0.2662 | 0.2270 |
| Tb927.11.4780 | 451.7608 | 437.8547 | 456.2810 | 373.5307 | 360.3171 | 385.3637 | 0.2659 | 0.9385 |
| Tb927.11.6740 | 661.0324 | 437.8547 | 681.9145 | 458.8251 | 485.3502 | 534.5880 | 0.2648 | 0.5341 |
| Tb927.6.1570 | 627.8147 | 630.6059 | 684.4215 | 506.2517 | 552.1783 | 559.9878 | 0.2647 | 1.0639 |
| Tb927.3.5120 | 382.0036 | 373.6042 | 330.9291 | 297.4275 | 309.8111 | 295.6704 | 0.2643 | 0.7710 |
| Tb927.6.2010 | 305.6029 | 428.3361 | 290.8165 | 262.8685 | 329.2128 | 263.9206 | 0.2633 | 0.4485 |
| Tb927.10.15040 | 249.1328 | 187.9919 | 263.2390 | 198.8977 | 186.9338 | 196.0553 | 0.2630 | 0.4899 |
| Tb927.8.600 | 69.7572 | 14.2779 | 100.2815 | 69.8532 | 32.9521 | 50.4029 | 0.2622 | 0.1067 |
| Tb927.10.9280 | 122.9055 | 61.8708 | 35.0985 | 50.7355 | 60.9767 | 69.0559 | 0.2619 | 0.1538 |
| Tb927.2.2220 | 63.1136 | 214.1680 | 253.2109 | 133.8240 | 143.8189 | 168.2742 | 0.2612 | 0.1747 |
| Tb927.3.5540 | 202.6280 | 226.0663 | 185.5208 | 179.0447 | 162.6047 | 171.8460 | 0.2603 | 0.5026 |
| Tb927.9.4530 | 298.9594 | 328.3910 | 218.1123 | 254.0450 | 184.7780 | 267.4924 | 0.2594 | 0.3680 |
| Tb927.1.1060 | 93.0096 | 71.3893 | 107.8027 | 87.5003 | 72.3714 | 67.0715 | 0.2592 | 0.2606 |
| Tb927.7.1840 | 285.6723 | 233.2052 | 203.0701 | 204.0448 | 192.7851 | 202.8021 | 0.2591 | 0.4994 |
| Tb927.11.4230 | 581.3099 | 725.7917 | 744.5904 | 591.9138 | 575.2755 | 554.4316 | 0.2587 | 0.8758 |
| Tb927.11.2810 | 342.1424 | 309.3538 | 290.8165 | 266.5450 | 229.7407 | 289.7173 | 0.2587 | 0.5601 |
| Tb927.11.10450 | 322.2118 | 249.8627 | 248.1968 | 220.2213 | 245.4468 | 215.8989 | 0.2580 | 0.5238 |
| Tb927.6.4590 | 279.0287 | 264.1406 | 130.3660 | 202.2066 | 172.1515 | 187.7209 | 0.2559 | 0.2782 |
| Tb927.8.2230 | 587.9534 | 247.4831 | 328.4220 | 315.8099 | 325.2093 | 327.8171 | 0.2558 | 0.2822 |
| Tb927.6.1950 | 800.5468 | 685.3377 | 691.9426 | 650.7375 | 599.2967 | 569.1159 | 0.2554 | 0.9287 |
| Tb927.5.3290 | 959.9918 | 849.5332 | 965.2098 | 726.4731 | 786.8464 | 808.4303 | 0.2552 | 1.1199 |
| Tb927.7.3090 | 229.2022 | 221.3070 | 260.7320 | 199.2654 | 229.1247 | 167.8773 | 0.2541 | 0.4290 |
| Tb927.11.460 | 1511.4057 | 1242.1746 | 952.6746 | 1007.3564 | 1033.5250 | 1061.2384 | 0.2534 | 0.6263 |
| Tb927.6.4560 | 219.2369 | 276.0388 | 225.6335 | 213.6037 | 185.3939 | 208.3583 | 0.2532 | 0.4914 |

| | | | | | | | | |
|---|---|---|---|---|---|---|---|---|
| Tb927.8.2350 | 332.1771 | 295.0760 | 320.9009 | 272.4274 | 302.4200 | 219.0739 | 0.2528 | 0.4829 |
| Tb927.8.6930 | 46.5048 | 49.9725 | 67.6900 | 53.3090 | 41.5751 | 43.6560 | 0.2526 | 0.1958 |
| Tb927.1.1175 | 166.0885 | 142.7787 | 175.4927 | 164.3388 | 95.7766 | 146.4461 | 0.2523 | 0.2768 |
| Tb927.9.2853 | 451.7608 | 447.3732 | 413.6613 | 354.0453 | 356.6216 | 390.9199 | 0.2521 | 0.7910 |
| Tb927.11.15790 | 26.5742 | 59.4911 | 62.6760 | 45.5884 | 44.3467 | 36.9092 | 0.2518 | 0.1623 |
| Tb927.4.3750 | 3.3218 | 2.3796 | 2.5070 | 3.3088 | 1.5398 | 1.9844 | 0.2515 | 0.0401 |
| Tb927.11.4930 | 36.5395 | 47.5929 | 77.7182 | 37.5001 | 62.5166 | 36.9092 | 0.2507 | 0.1476 |
| Tb927.1.2120 | 375.3601 | 504.4847 | 386.0839 | 316.9128 | 340.2995 | 410.3667 | 0.2505 | 0.4952 |
| Tb927.11.10040 | 1378.5349 | 1399.2312 | 1401.4345 | 1173.1658 | 1154.5546 | 1187.0472 | 0.2504 | 1.8360 |
| Tb927.11.7380 | 13.2871 | 54.7318 | 167.9716 | 49.2649 | 81.9183 | 68.6590 | 0.2500 | 0.0928 |
| Tb927.8.4490 | 116.2620 | 154.6769 | 205.5772 | 136.3975 | 128.1128 | 139.3024 | 0.2499 | 0.3189 |
| Tb927.7.3670 | 827.1209 | 635.3652 | 779.6890 | 554.4137 | 667.0486 | 659.6030 | 0.2497 | 0.6890 |
| Tb927.2.1890 | 312.2465 | 452.1325 | 371.0417 | 313.6040 | 319.9739 | 327.0234 | 0.2492 | 0.5578 |
| Tb927.10.910 | 511.5527 | 516.3829 | 586.6470 | 402.5749 | 481.0388 | 476.6445 | 0.2487 | 0.7126 |
| Tb927.10.6940 | 63.1136 | 59.4911 | 42.6197 | 42.6472 | 53.5856 | 42.0685 | 0.2481 | 0.1902 |
| Tb927.7.7497 | 89.6878 | 95.1858 | 188.0279 | 108.8239 | 104.0916 | 102.7901 | 0.2480 | 0.2213 |
| Tb927.10.1490 | 1295.4906 | 1244.5543 | 1516.7583 | 1111.7685 | 1214.6075 | 1091.0039 | 0.2480 | 1.0430 |
| Tb927.6.3780 | 491.6221 | 337.9096 | 350.9854 | 297.0598 | 352.6180 | 338.9296 | 0.2471 | 0.4746 |
| Tb927.1.4780 | 56.4701 | 26.1761 | 125.3519 | 62.1326 | 55.1254 | 58.3403 | 0.2465 | 0.1223 |
| Tb927.7.2940 | 3.3218 | 4.7593 | 5.0141 | 6.2500 | 3.6956 | 1.1906 | 0.2455 | 0.0446 |
| Tb927.5.3320 | 106.2967 | 157.0566 | 95.2675 | 119.8534 | 82.2262 | 101.9964 | 0.2451 | 0.2401 |
| Tb927.11.13650 | 69.7572 | 57.1115 | 20.0563 | 36.7648 | 41.8830 | 44.0529 | 0.2449 | 0.1326 |
| Tb927.10.5380 | 3.3218 | 42.8336 | 52.6478 | 29.4119 | 28.9486 | 26.5905 | 0.2441 | 0.0877 |
| Tb927.7.1610 | 607.8841 | 602.0501 | 649.3230 | 512.5017 | 518.6103 | 540.9379 | 0.2429 | 0.9876 |
| Tb927.6.4940 | 142.8361 | 233.2052 | 145.4082 | 122.0592 | 157.0613 | 163.9086 | 0.2429 | 0.2766 |
| Tb927.9.2885 | 455.0826 | 418.8175 | 483.8584 | 379.0454 | 376.0233 | 391.7137 | 0.2429 | 0.7812 |
| Tb927.7.1150 | 172.7321 | 118.9822 | 55.1548 | 58.4561 | 114.5624 | 118.2682 | 0.2420 | 0.1428 |
| Tb927.3.5520 | 767.3290 | 997.0712 | 541.5203 | 722.4289 | 662.1212 | 566.3378 | 0.2418 | 0.3822 |
| Tb927.11.9440 | 1258.9511 | 1106.5349 | 1155.7447 | 940.0767 | 1085.5708 | 947.3359 | 0.2413 | 1.0089 |
| Tb927.10.15880 | 152.8015 | 138.0194 | 82.7323 | 114.3386 | 89.6173 | 110.7276 | 0.2401 | 0.2410 |
| Tb927.10.290 | 880.2693 | 437.8547 | 531.4922 | 565.0755 | 458.8654 | 535.7786 | 0.2399 | 0.3204 |
| Tb927.10.6220 | 292.3158 | 168.9548 | 298.3376 | 226.4714 | 205.4116 | 208.7552 | 0.2395 | 0.3220 |
| Tb927.3.4150 | 1212.4463 | 1432.5462 | 1251.0122 | 1063.2389 | 1119.7548 | 1125.1350 | 0.2386 | 1.1533 |
| Tb927.11.4150 | 79.7225 | 90.4265 | 70.1971 | 62.5002 | 68.0599 | 73.4215 | 0.2385 | 0.2429 |
| Tb927.8.1020 | 647.7453 | 414.0582 | 483.8584 | 351.1041 | 533.7005 | 420.2885 | 0.2383 | 0.3579 |
| Tb927.1.740 | 720.8243 | 1092.2570 | 852.3931 | 775.3703 | 701.5405 | 790.5710 | 0.2380 | 0.5653 |
| Tb927.10.15390 | 79.7225 | 109.4637 | 85.2393 | 72.4267 | 83.1501 | 78.5809 | 0.2373 | 0.2563 |
| Tb927.5.1870 | 348.7859 | 237.9645 | 358.5065 | 227.2067 | 293.4891 | 279.0017 | 0.2365 | 0.3691 |
| Tb927.4.570 | 262.4199 | 140.3990 | 115.3238 | 159.9270 | 137.9676 | 137.7149 | 0.2358 | 0.2177 |
| Tb927.2.2140 | 235.8457 | 247.4831 | 200.5631 | 156.9858 | 226.0451 | 197.2459 | 0.2356 | 0.3497 |
| Tb927.11.15370 | 9.9653 | 40.4540 | 25.0704 | 26.4707 | 26.4848 | 12.3031 | 0.2352 | 0.0886 |
| Tb927.11.690 | 272.3852 | 297.4556 | 541.5203 | 291.5451 | 333.2164 | 322.2609 | 0.2351 | 0.2821 |
| Tb927.9.1660 | 53.1483 | 102.3247 | 50.1408 | 52.2061 | 43.4228 | 80.5652 | 0.2346 | 0.1423 |
| Tb927.9.4450 | 1468.2227 | 1149.3685 | 1108.1110 | 1066.5478 | 975.0120 | 1118.3882 | 0.2338 | 0.7281 |
| Tb927.7.2260 | 531.4833 | 747.2085 | 852.3931 | 555.8843 | 680.9070 | 584.1971 | 0.2315 | 0.4454 |
| Tb927.11.2820 | 209.2716 | 309.3538 | 188.0279 | 204.4125 | 204.7956 | 195.2615 | 0.2310 | 0.3329 |
| Tb927.8.7920 | 219.2369 | 192.7512 | 238.1687 | 187.5006 | 182.9302 | 182.9585 | 0.2308 | 0.4454 |
| Tb927.11.12640 | 584.6317 | 440.2343 | 621.7455 | 531.6195 | 408.0514 | 461.5633 | 0.2307 | 0.4567 |
| Tb927.10.4130 | 843.7298 | 1156.5074 | 1163.2658 | 893.3854 | 910.0317 | 903.2830 | 0.2298 | 0.6774 |
| Tb927.10.7090 | 59.7919 | 154.6769 | 100.2815 | 93.3827 | 96.7005 | 81.3590 | 0.2298 | 0.1805 |
| Tb927.11.16030 | 604.5623 | 475.9290 | 639.2948 | 484.9281 | 474.8795 | 504.0287 | 0.2297 | 0.6187 |
| Tb927.8.3220 | 1853.5481 | 1527.7320 | 1965.5181 | 1455.5197 | 1589.7068 | 1510.8956 | 0.2295 | 0.8926 |
| Tb927.10.5960 | 79.7225 | 78.5283 | 135.3801 | 86.0297 | 66.2121 | 99.6151 | 0.2284 | 0.1889 |
| Tb927.6.4040 | 179.3756 | 287.9370 | 345.9713 | 224.6331 | 219.2699 | 255.1893 | 0.2281 | 0.2946 |
| Tb927.1.1550 | 352.1077 | 316.4928 | 298.3376 | 295.5892 | 242.3672 | 286.1454 | 0.2272 | 0.4821 |
| Tb927.9.4300 | 69.7572 | 30.9354 | 102.7886 | 46.6913 | 48.3502 | 78.5809 | 0.2266 | 0.1207 |
| Tb927.11.3470 | 793.9032 | 875.7093 | 807.2664 | 723.1642 | 691.6857 | 705.6402 | 0.2265 | 1.0291 |
| Tb927.10.14910 | 1574.5193 | 1354.0179 | 1311.1811 | 1290.0779 | 1161.0219 | 1166.0129 | 0.2260 | 0.9471 |
| Tb927.3.3560 | 182.6974 | 180.8530 | 208.0842 | 177.5741 | 157.0613 | 154.7805 | 0.2258 | 0.3872 |
| Tb927.11.4160 | 893.5563 | 754.3474 | 1020.3646 | 755.5173 | 914.6512 | 610.3907 | 0.2256 | 0.4331 |
| Tb927.10.12980 | 186.0192 | 176.0937 | 97.7745 | 117.2798 | 128.7287 | 145.6524 | 0.2255 | 0.2329 |
| Tb927.11.15470 | 866.9822 | 709.1342 | 747.0975 | 614.3403 | 732.3369 | 635.3937 | 0.2246 | 0.6715 |
| Tb927.4.3600 | 13.2871 | 42.8336 | 10.0282 | 25.0001 | 16.6300 | 15.8749 | 0.2240 | 0.0787 |
| Tb927.9.2855 | 421.8649 | 494.9661 | 378.5628 | 343.3835 | 362.7808 | 405.2073 | 0.2231 | 0.5108 |
| Tb927.11.15800 | 2152.5075 | 2146.4396 | 2356.6161 | 1802.2120 | 2045.1846 | 1857.3657 | 0.2228 | 1.2144 |
| Tb927.5.590 | 1707.3902 | 1689.5478 | 1358.8148 | 1335.6663 | 1418.7872 | 1318.0153 | 0.2222 | 0.8623 |
| Tb927.6.2060 | 262.4199 | 361.7060 | 255.7179 | 282.7216 | 221.4257 | 253.2050 | 0.2217 | 0.3556 |
| Tb927.11.220 | 591.2752 | 668.6802 | 872.4494 | 552.5754 | 553.4102 | 729.4526 | 0.2196 | 0.4017 |
| Tb927.10.10980 | 26.5742 | 45.2133 | 17.5493 | 30.1472 | 25.2530 | 21.8280 | 0.2194 | 0.1039 |
| Tb927.11.15650 | 53.1483 | 59.4911 | 50.1408 | 38.2354 | 44.3467 | 57.5466 | 0.2193 | 0.1589 |
| Tb927.10.4920 | 176.0539 | 302.2149 | 265.7461 | 201.4713 | 242.0592 | 200.4209 | 0.2183 | 0.2959 |
| Tb927.10.730 | 222.5586 | 195.1309 | 157.9434 | 156.9858 | 196.4806 | 138.9056 | 0.2182 | 0.2814 |
| Tb927.9.11560 | 176.0539 | 204.6495 | 213.0983 | 144.8534 | 176.7710 | 190.8959 | 0.2177 | 0.3296 |
| Tb927.2.160 | 19.9306 | 26.1761 | 67.6900 | 30.5148 | 44.0388 | 24.2093 | 0.2171 | 0.0936 |

| | | | | | | | | |
|---|---|---|---|---|---|---|---|---|
| Tb927.9.2060 | 641.1018 | 464.0307 | 323.4080 | 423.1632 | 397.8887 | 403.2230 | 0.2161 | 0.3006 |
| Tb927.3.4460 | 372.0383 | 192.7512 | 210.5912 | 201.8389 | 224.5053 | 235.7426 | 0.2158 | 0.2451 |
| Tb927.10.11380 | 59.7919 | 16.6575 | 32.5915 | 27.2060 | 39.7273 | 25.0030 | 0.2155 | 0.0964 |
| Tb927.7.3860 | 272.3852 | 385.5025 | 373.5487 | 326.4717 | 297.1846 | 269.8737 | 0.2150 | 0.3945 |
| Tb927.8.1460 | 767.3290 | 763.8660 | 752.1115 | 628.3110 | 696.3051 | 643.3312 | 0.2137 | 0.8636 |
| Tb927.8.630 | 674.3195 | 659.1616 | 626.7596 | 566.9137 | 594.0613 | 527.8411 | 0.2132 | 0.7624 |
| Tb927.8.5110 | 1235.6987 | 1670.5107 | 1494.1949 | 1245.2248 | 1396.9218 | 1162.0442 | 0.2129 | 0.6168 |
| Tb927.6.4620 | 112.9402 | 102.3247 | 62.6760 | 86.0297 | 48.3502 | 104.7745 | 0.2126 | 0.1394 |
| Tb927.11.4700 | 222.5586 | 316.4928 | 160.4505 | 209.9272 | 190.9373 | 204.3896 | 0.2120 | 0.2490 |
| Tb927.11.3950 | 1219.0899 | 1527.7320 | 1263.5474 | 1144.1216 | 1171.1846 | 1155.2973 | 0.2115 | 0.8225 |
| Tb927.10.14200 | 176.0539 | 292.6963 | 238.1687 | 168.3829 | 178.0028 | 267.8893 | 0.2107 | 0.2234 |
| Tb927.6.5140 | 428.5084 | 649.6430 | 451.2669 | 424.2662 | 459.7893 | 442.5134 | 0.2106 | 0.3982 |
| Tb927.10.1190 | 9.9653 | 38.0743 | 7.5211 | 11.3971 | 18.7858 | 18.6530 | 0.2105 | 0.0651 |
| Tb927.10.14040 | 73.0790 | 159.4362 | 47.6337 | 78.6767 | 77.2988 | 87.7089 | 0.2100 | 0.1248 |
| Tb927.7.2985 | 53.1483 | 23.7964 | 12.5352 | 22.7942 | 21.5574 | 31.3530 | 0.2094 | 0.0859 |
| Tb927.11.5530 | 46.5048 | 116.6026 | 50.1408 | 71.3238 | 36.6476 | 78.1840 | 0.2094 | 0.1086 |
| Tb927.4.2400 | 129.5491 | 47.5929 | 135.3801 | 96.3239 | 85.3058 | 86.9152 | 0.2093 | 0.1423 |
| Tb927.6.4010 | 222.5586 | 314.1131 | 210.5912 | 220.5890 | 179.8506 | 248.4425 | 0.2093 | 0.2780 |
| Tb927.3.1920 | 328.8553 | 399.7803 | 353.4924 | 306.2510 | 330.4447 | 302.4172 | 0.2092 | 0.5068 |
| Tb927.8.2500 | 156.1232 | 135.6398 | 80.2252 | 119.1181 | 112.0987 | 88.5027 | 0.2091 | 0.1902 |
| Tb927.10.2330 | 860.3386 | 982.7933 | 679.4074 | 679.7817 | 734.4926 | 769.1399 | 0.2084 | 0.5025 |
| Tb927.10.15550 | 1408.4308 | 1430.1665 | 1654.6454 | 1334.5634 | 1297.4496 | 1260.8656 | 0.2084 | 0.9763 |
| Tb927.4.2430 | 33.2177 | 83.2876 | 30.0845 | 29.4119 | 42.8069 | 55.9591 | 0.2084 | 0.0991 |
| Tb927.7.7230 | 259.0981 | 371.2246 | 102.7886 | 166.1770 | 241.4433 | 227.0114 | 0.2083 | 0.1409 |
| Tb927.10.3270 | 79.7225 | 54.7318 | 37.6056 | 56.6178 | 34.4919 | 56.3560 | 0.2081 | 0.1245 |
| Tb927.10.8310 | 252.4546 | 233.2052 | 300.8446 | 209.1919 | 215.2664 | 257.1737 | 0.2078 | 0.3560 |
| Tb927.11.2840 | 79.7225 | 26.1761 | 80.2252 | 54.7796 | 45.8865 | 59.1341 | 0.2076 | 0.1166 |
| Tb927.6.1990 | 335.4988 | 218.9273 | 330.9291 | 290.4422 | 216.1903 | 257.5706 | 0.2075 | 0.2889 |
| Tb927.3.2060 | 122.9055 | 80.9079 | 57.6619 | 74.6326 | 79.1466 | 69.8497 | 0.2070 | 0.1680 |
| Tb927.9.2845 | 441.7955 | 433.0954 | 468.8162 | 382.7219 | 366.4764 | 415.9229 | 0.2067 | 0.5836 |
| Tb927.10.5400 | 102.9749 | 38.0743 | 40.1126 | 61.0296 | 37.8795 | 55.5622 | 0.2061 | 0.1087 |
| Tb927.6.3630 | 654.3888 | 609.1891 | 644.3089 | 566.9137 | 527.8492 | 557.6066 | 0.2060 | 0.7644 |
| Tb927.2.5750 | 431.8302 | 594.9112 | 483.8584 | 441.1780 | 389.8816 | 484.9788 | 0.2046 | 0.4198 |
| Tb927.9.7770 | 484.9785 | 699.6156 | 571.6048 | 518.0165 | 473.6476 | 539.3504 | 0.2042 | 0.4529 |
| Tb927.7.2990 | 461.7261 | 337.9096 | 388.5910 | 361.0306 | 316.8943 | 348.8514 | 0.2036 | 0.4311 |
| Tb927.9.14240 | 33.2177 | 11.8982 | 30.0845 | 11.7647 | 33.2600 | 19.4468 | 0.2032 | 0.0735 |
| Tb927.7.2980 | 56.4701 | 23.7964 | 7.5211 | 26.1030 | 21.8654 | 26.5905 | 0.2032 | 0.0732 |
| Tb927.7.5250 | 352.1077 | 378.3635 | 403.6332 | 368.3836 | 321.8217 | 297.2579 | 0.2025 | 0.4441 |
| Tb927.11.7460 | 252.4546 | 171.3344 | 185.5208 | 168.3829 | 192.7851 | 163.9086 | 0.2025 | 0.2878 |
| Tb927.4.760 | 2468.0757 | 2082.1892 | 2306.4754 | 1891.1829 | 2040.2572 | 2018.4962 | 0.2025 | 1.0192 |
| Tb927.4.3360 | 53.1483 | 35.6947 | 27.5774 | 20.5883 | 46.8104 | 32.5436 | 0.2024 | 0.0970 |
| Tb927.11.8940 | 508.2309 | 418.8175 | 706.9848 | 469.8545 | 442.2354 | 509.1881 | 0.2021 | 0.3311 |
| Tb927.10.9990 | 29.8959 | 57.1115 | 32.5915 | 37.5001 | 29.2565 | 38.4967 | 0.2019 | 0.1151 |
| Tb927.11.16310 | 162.7668 | 318.8724 | 355.9995 | 223.5302 | 274.3954 | 235.3457 | 0.2011 | 0.2117 |
| Tb927.8.3380 | 129.5491 | 116.6026 | 100.2815 | 104.7798 | 93.0049 | 102.3932 | 0.2007 | 0.2428 |
| Tb927.11.13500 | 883.5910 | 782.9032 | 666.8722 | 716.1789 | 647.3390 | 661.1904 | 0.2006 | 0.5734 |
| Tb927.5.1890 | 63.1136 | 88.0469 | 17.5493 | 35.2942 | 49.2741 | 62.3091 | 0.1995 | 0.0892 |
| Tb927.10.880 | 46.5048 | 111.8433 | 85.2393 | 63.6032 | 95.1607 | 55.5622 | 0.1989 | 0.1263 |
| Tb927.8.4910 | 581.3099 | 604.4298 | 561.5766 | 480.5163 | 484.7343 | 559.1941 | 0.1977 | 0.5819 |
| Tb927.11.14180 | 378.6819 | 395.0210 | 398.6191 | 372.7954 | 347.6906 | 302.8141 | 0.1972 | 0.4526 |
| Tb927.11.640 | 1229.0552 | 1270.7303 | 819.8016 | 923.5326 | 1074.7921 | 894.5518 | 0.1971 | 0.3793 |
| Tb927.10.640 | 255.7763 | 207.0291 | 343.4643 | 238.6038 | 233.1283 | 231.7738 | 0.1970 | 0.2878 |
| Tb927.11.11590 | 876.9475 | 663.9209 | 902.5338 | 688.6053 | 617.1586 | 825.0990 | 0.1958 | 0.3941 |
| Tb927.11.8150 | 259.0981 | 347.4281 | 330.9291 | 266.9127 | 273.4715 | 283.3673 | 0.1953 | 0.3956 |
| Tb927.10.6410 | 39.8612 | 61.8708 | 110.3097 | 62.1326 | 72.0634 | 52.7841 | 0.1951 | 0.1207 |
| Tb927.2.6240 | 9.9653 | 23.7964 | 2.5070 | 16.5442 | 8.3150 | 7.1437 | 0.1947 | 0.0483 |
| Tb927.7.4430 | 53.1483 | 85.6672 | 228.1405 | 113.2357 | 103.4757 | 105.9651 | 0.1946 | 0.1054 |
| Tb927.11.6870 | 395.2907 | 345.0485 | 401.1262 | 306.6187 | 319.9739 | 369.8857 | 0.1941 | 0.4226 |
| Tb927.11.13410 | 813.8338 | 675.8191 | 639.2948 | 618.0168 | 616.2347 | 619.9157 | 0.1936 | 0.5969 |
| Tb927.6.4510 | 338.8206 | 354.5671 | 396.1121 | 301.4716 | 341.5314 | 311.5453 | 0.1933 | 0.4506 |
| Tb927.10.7150 | 488.3003 | 585.3926 | 782.1960 | 520.2224 | 524.4616 | 583.8002 | 0.1932 | 0.3549 |
| Tb927.10.2230 | 19.9306 | 21.4168 | 22.5633 | 18.3824 | 19.4017 | 18.2562 | 0.1932 | 0.0903 |
| Tb927.3.4230 | 119.5837 | 292.6963 | 80.2252 | 120.5886 | 149.3622 | 162.7179 | 0.1931 | 0.1151 |
| Tb927.4.4650 | 368.7166 | 599.6705 | 388.5910 | 388.9719 | 391.4214 | 411.9542 | 0.1925 | 0.3031 |
| Tb927.11.3410 | 129.5491 | 64.2504 | 160.4505 | 97.0592 | 96.3925 | 115.4900 | 0.1925 | 0.1467 |
| Tb927.1.1010 | 69.7572 | 147.5380 | 172.9857 | 106.9857 | 119.1818 | 119.0619 | 0.1920 | 0.1596 |
| Tb927.10.2690 | 308.9247 | 383.1228 | 330.9291 | 293.7510 | 255.9175 | 349.2483 | 0.1914 | 0.3278 |
| Tb927.3.5190 | 23.2524 | 14.2779 | 90.2534 | 20.9560 | 45.8865 | 45.6404 | 0.1913 | 0.0647 |
| Tb927.10.10240 | 9.9653 | 4.7593 | 2.5070 | 6.2500 | 4.0035 | 4.3656 | 0.1912 | 0.0411 |
| Tb927.11.16500 | 225.8804 | 314.1131 | 318.3939 | 262.5009 | 221.1177 | 273.0486 | 0.1911 | 0.3044 |
| Tb927.11.9560 | 840.4080 | 1135.0906 | 902.5338 | 823.5322 | 778.5314 | 925.5079 | 0.1910 | 0.4752 |
| Tb927.9.14330 | 2112.6462 | 2346.3298 | 1855.2084 | 1872.0652 | 1779.1043 | 1881.9718 | 0.1909 | 0.7653 |
| Tb927.9.10820 | 279.0287 | 190.3716 | 225.6335 | 200.7360 | 214.3425 | 189.3084 | 0.1908 | 0.2972 |
| Tb927.8.5530 | 644.4235 | 744.8288 | 842.3649 | 605.5168 | 717.8626 | 636.9812 | 0.1905 | 0.4914 |

| | | | | | | | | |
|---|---|---|---|---|---|---|---|---|
| Tb927.11.2650 | 26.5742 | 52.3522 | 100.2815 | 50.3678 | 49.8901 | 58.7372 | 0.1905 | 0.1014 |
| Tb927.10.2520 | 242.4893 | 147.5380 | 250.7038 | 154.4123 | 190.3214 | 214.7083 | 0.1903 | 0.2096 |
| Tb927.6.1120 | 481.6568 | 361.7060 | 418.6754 | 361.7659 | 319.0500 | 421.8760 | 0.1901 | 0.3467 |
| Tb927.9.5630 | 89.6878 | 121.3619 | 52.6478 | 91.5444 | 62.2086 | 77.7871 | 0.1900 | 0.1328 |
| Tb927.11.10700 | 282.3505 | 306.9742 | 458.7880 | 300.7363 | 342.1473 | 278.6049 | 0.1899 | 0.2699 |
| Tb927.9.5320 | 46.5048 | 42.8336 | 22.5633 | 55.5149 | 18.4778 | 23.8124 | 0.1880 | 0.0760 |
| Tb927.11.16990 | 159.4450 | 118.9822 | 115.3238 | 100.7356 | 113.9464 | 128.5869 | 0.1873 | 0.2122 |
| Tb927.4.910 | 205.9498 | 114.2230 | 110.3097 | 97.0592 | 139.5074 | 137.7149 | 0.1872 | 0.1592 |
| Tb927.11.16760 | 890.2346 | 768.6253 | 752.1115 | 651.1052 | 703.6963 | 758.0275 | 0.1866 | 0.5739 |
| Tb927.3.3540 | 265.7417 | 366.4653 | 421.1825 | 316.5452 | 305.1917 | 309.5610 | 0.1864 | 0.3208 |
| Tb927.4.2480 | 348.7859 | 425.9564 | 376.0558 | 285.2951 | 387.7259 | 340.5170 | 0.1864 | 0.3350 |
| Tb927.10.590 | 26.5742 | 26.1761 | 17.5493 | 29.4119 | 10.4708 | 21.8280 | 0.1857 | 0.0706 |
| Tb927.4.1400 | 265.7417 | 180.8530 | 180.5068 | 133.8240 | 202.3319 | 211.9302 | 0.1857 | 0.1931 |
| Tb927.9.5380 | 63.1136 | 49.9725 | 22.5633 | 36.0295 | 33.2600 | 48.8154 | 0.1853 | 0.0970 |
| Tb927.7.7180 | 405.2560 | 447.3732 | 478.8443 | 356.2512 | 397.2727 | 421.4791 | 0.1842 | 0.4401 |
| Tb927.6.4600 | 63.1136 | 69.0097 | 122.8449 | 68.7502 | 88.6934 | 68.2622 | 0.1837 | 0.1364 |
| Tb927.11.5440 | 504.9092 | 530.6608 | 421.1825 | 468.7516 | 409.8992 | 404.8105 | 0.1819 | 0.4163 |
| Tb927.8.6870 | 973.2788 | 901.8854 | 910.0550 | 787.5027 | 808.4038 | 856.0551 | 0.1817 | 0.7539 |
| Tb927.9.10250 | 252.4546 | 226.0663 | 268.2531 | 240.8096 | 218.9619 | 198.0396 | 0.1813 | 0.3152 |
| Tb927.10.13440 | 584.6317 | 687.7174 | 699.4637 | 559.5607 | 624.5497 | 559.9878 | 0.1812 | 0.5248 |
| Tb927.4.740 | 465.0479 | 237.9645 | 283.2953 | 295.2216 | 288.8696 | 279.3986 | 0.1812 | 0.2142 |
| Tb927.9.9400 | 29.8959 | 47.5929 | 60.1689 | 41.5443 | 37.8795 | 43.6560 | 0.1808 | 0.1143 |
| Tb927.7.750 | 252.4546 | 257.0016 | 255.7179 | 215.4419 | 222.9655 | 237.3301 | 0.1802 | 0.3632 |
| Tb927.7.710 | 903.5217 | 1111.2941 | 1005.3224 | 932.7238 | 826.8816 | 913.9986 | 0.1798 | 0.5855 |
| Tb927.5.690 | 112.9402 | 85.6672 | 67.6900 | 68.0149 | 89.9253 | 75.0090 | 0.1789 | 0.1518 |
| Tb927.8.5700 | 265.7417 | 297.4556 | 323.4080 | 291.5451 | 254.0698 | 240.9019 | 0.1773 | 0.3291 |
| Tb927.9.10930 | 448.4391 | 602.0501 | 393.6050 | 477.2075 | 374.7914 | 427.8291 | 0.1772 | 0.2849 |
| Tb927.8.8110 | 33.2177 | 66.6301 | 70.1971 | 57.3531 | 48.0423 | 47.2279 | 0.1769 | 0.1166 |
| Tb927.10.2980 | 328.8553 | 335.5299 | 363.5206 | 309.9275 | 291.9493 | 309.1641 | 0.1764 | 0.4209 |
| Tb927.4.4040 | 348.7859 | 207.0291 | 240.6757 | 222.0596 | 219.8858 | 257.5706 | 0.1763 | 0.2290 |
| Tb927.9.6470 | 149.4797 | 190.3716 | 195.5490 | 181.2506 | 128.1128 | 167.0835 | 0.1763 | 0.2117 |
| Tb927.1.3280 | 43.1830 | 83.2876 | 67.6900 | 64.3385 | 43.4228 | 66.2778 | 0.1757 | 0.1163 |
| Tb927.10.12150 | 275.7070 | 490.2068 | 413.6613 | 334.1923 | 376.6392 | 339.7233 | 0.1755 | 0.2511 |
| Tb927.10.4210 | 99.6531 | 109.4637 | 102.7886 | 68.0149 | 105.3235 | 103.1870 | 0.1755 | 0.1574 |
| Tb927.8.5160 | 634.4582 | 621.0873 | 774.6749 | 586.3991 | 676.2875 | 536.5723 | 0.1751 | 0.3920 |
| Tb927.8.610 | 770.6508 | 563.9758 | 837.3508 | 599.2668 | 629.7851 | 692.1465 | 0.1748 | 0.3481 |
| Tb927.4.3730 | 86.3660 | 104.7044 | 60.1689 | 62.5002 | 84.3820 | 75.8027 | 0.1739 | 0.1394 |
| Tb927.11.16850 | 16.6089 | 2.3796 | 25.0704 | 14.3383 | 17.2459 | 7.1437 | 0.1730 | 0.0454 |
| Tb927.11.11900 | 2471.3975 | 2263.0422 | 2497.0103 | 2060.3012 | 2226.5751 | 2124.0644 | 0.1727 | 0.9640 |
| Tb927.11.15070 | 212.5933 | 83.2876 | 135.3801 | 92.2797 | 136.1198 | 150.8117 | 0.1725 | 0.1205 |
| Tb927.4.3370 | 773.9726 | 706.7545 | 619.2385 | 697.7965 | 522.6138 | 640.1562 | 0.1724 | 0.3615 |
| Tb927.11.7970 | 149.4797 | 104.7044 | 127.8590 | 102.9415 | 109.9429 | 123.8244 | 0.1723 | 0.1944 |
| Tb927.11.13320 | 425.1867 | 304.5945 | 413.6613 | 322.0599 | 346.7667 | 342.1045 | 0.1719 | 0.3266 |
| Tb927.10.16080 | 53.1483 | 88.0469 | 57.6619 | 30.5148 | 73.9112 | 73.0246 | 0.1716 | 0.0919 |
| Tb927.10.7110 | 1046.3578 | 944.7190 | 1105.6040 | 902.5766 | 892.4778 | 952.8921 | 0.1715 | 0.6530 |
| Tb927.1.1610 | 9.9653 | 26.1761 | 25.0704 | 20.5883 | 22.7893 | 11.9062 | 0.1714 | 0.0635 |
| Tb927.11.5090 | 53.1483 | 21.4168 | 152.9293 | 59.5590 | 86.8457 | 55.9591 | 0.1714 | 0.0679 |
| Tb927.8.3210 | 36.5395 | 45.2133 | 15.0422 | 12.8677 | 37.2636 | 35.7186 | 0.1703 | 0.0627 |
| Tb927.5.3430 | 408.5778 | 411.6786 | 350.9854 | 358.0895 | 311.0430 | 371.4731 | 0.1697 | 0.3568 |
| Tb927.11.11320 | 205.9498 | 454.5122 | 609.2103 | 368.3836 | 434.8443 | 330.1983 | 0.1693 | 0.1390 |
| Tb927.4.4690 | 262.4199 | 471.1697 | 235.6616 | 315.8099 | 267.6202 | 282.1767 | 0.1685 | 0.1744 |
| Tb927.2.4470 | 1116.1150 | 1168.4056 | 1080.5336 | 970.5915 | 985.4827 | 1039.4104 | 0.1685 | 0.7529 |
| Tb927.9.9550 | 614.5276 | 766.2456 | 569.0977 | 555.1490 | 535.2403 | 648.4905 | 0.1679 | 0.3507 |
| Tb927.10.9120 | 212.5933 | 214.1680 | 223.1264 | 201.1036 | 183.5462 | 194.4678 | 0.1677 | 0.2978 |
| Tb927.4.900 | 63.1136 | 26.1761 | 82.7323 | 44.8531 | 59.1290 | 48.4185 | 0.1670 | 0.0908 |
| Tb927.2.3390 | 39.8612 | 19.0372 | 45.1267 | 37.5001 | 31.4123 | 23.0186 | 0.1669 | 0.0806 |
| Tb927.4.2300 | 754.0420 | 716.2731 | 882.4775 | 672.7964 | 726.7935 | 698.0996 | 0.1663 | 0.5007 |
| Tb927.6.2440 | 102.9749 | 116.6026 | 82.7323 | 115.4416 | 63.7484 | 90.4870 | 0.1662 | 0.1272 |
| Tb927.6.3930 | 76.4007 | 152.2973 | 45.1267 | 75.3679 | 79.4545 | 90.4870 | 0.1661 | 0.0959 |
| Tb927.9.2811 | 465.0479 | 430.7157 | 393.6050 | 379.0454 | 371.4038 | 396.8730 | 0.1646 | 0.4159 |
| Tb927.11.16290 | 308.9247 | 314.1131 | 363.5206 | 337.8688 | 291.6413 | 252.0144 | 0.1641 | 0.2759 |
| Tb927.8.7510 | 46.5048 | 52.3522 | 87.7463 | 61.3973 | 38.4954 | 67.8653 | 0.1641 | 0.0972 |
| Tb927.7.760 | 122.9055 | 138.0194 | 172.9857 | 132.3534 | 131.8083 | 125.4119 | 0.1627 | 0.2040 |
| Tb927.8.1710 | 272.3852 | 199.8902 | 386.0839 | 248.8979 | 306.4235 | 211.5333 | 0.1620 | 0.1640 |
| Tb927.11.14520 | 594.5970 | 561.5962 | 561.5766 | 541.9136 | 514.9147 | 476.2476 | 0.1620 | 0.4672 |
| Tb927.3.5450 | 1033.0707 | 1451.5834 | 1125.6603 | 1088.9743 | 1186.8908 | 957.2577 | 0.1618 | 0.3479 |
| Tb927.11.8950 | 162.7668 | 197.5105 | 100.2815 | 169.8535 | 100.3961 | 141.6837 | 0.1614 | 0.1272 |
| Tb927.10.5470 | 494.9438 | 494.9661 | 358.5065 | 392.2808 | 360.6251 | 451.6415 | 0.1608 | 0.2759 |
| Tb927.10.14980 | 720.8243 | 632.9855 | 579.1259 | 546.6930 | 586.6702 | 590.5470 | 0.1602 | 0.4430 |
| Tb927.11.13690 | 169.4103 | 66.6301 | 42.6197 | 69.1179 | 93.9288 | 82.9465 | 0.1602 | 0.0832 |
| Tb927.8.680 | 96.3314 | 71.3893 | 102.7886 | 79.7797 | 77.2988 | 84.1371 | 0.1600 | 0.1507 |
| Tb927.8.4060 | 212.5933 | 285.5574 | 233.1546 | 200.7360 | 227.8929 | 229.3926 | 0.1594 | 0.2521 |
| Tb927.11.14390 | 179.3756 | 159.4362 | 243.1827 | 190.4418 | 154.5976 | 177.0054 | 0.1592 | 0.1937 |
| Tb927.11.6220 | 318.8900 | 323.6317 | 345.9713 | 276.1039 | 281.4785 | 329.8015 | 0.1576 | 0.3089 |

| | | | | | | | | |
|---|---|---|---|---|---|---|---|---|
| Tb927.5.2800 | 182.6974 | 278.4184 | 200.5631 | 230.1478 | 192.4771 | 173.8304 | 0.1572 | 0.1883 |
| Tb927.11.8260 | 43.1830 | 30.9354 | 62.6760 | 44.1178 | 37.8795 | 40.8779 | 0.1551 | 0.0931 |
| Tb927.11.10280 | 7165.0596 | 7419.7326 | 7593.8195 | 6616.5667 | 6925.4799 | 6386.0837 | 0.1547 | 1.1527 |
| Tb927.8.3090 | 33.2177 | 157.0566 | 32.5915 | 71.3238 | 60.9767 | 69.8497 | 0.1543 | 0.0622 |
| Tb927.10.10050 | 89.6878 | 9.5186 | 32.5915 | 44.1178 | 31.7202 | 40.4810 | 0.1529 | 0.0525 |
| Tb927.11.4240 | 441.7955 | 437.8547 | 559.0696 | 439.7074 | 381.5666 | 475.4539 | 0.1526 | 0.2879 |
| Tb927.9.3280 | 69.7572 | 111.8433 | 75.2112 | 55.8825 | 97.9323 | 78.5809 | 0.1520 | 0.1058 |
| Tb927.11.1600 | 395.2907 | 276.0388 | 188.0279 | 261.7656 | 206.9514 | 301.2266 | 0.1511 | 0.1421 |
| Tb927.11.14870 | 1185.8722 | 856.6721 | 917.5761 | 926.1061 | 923.2741 | 808.8272 | 0.1502 | 0.3350 |
| Tb927.11.11500 | 269.0634 | 268.8999 | 325.9150 | 293.7510 | 226.0451 | 260.3487 | 0.1499 | 0.2338 |
| Tb927.9.6880 | 577.9881 | 497.3458 | 644.3089 | 491.5458 | 510.9112 | 546.4941 | 0.1498 | 0.3507 |
| Tb927.10.8040 | 564.7010 | 447.3732 | 626.7596 | 495.2223 | 435.1522 | 545.7004 | 0.1496 | 0.2697 |
| Tb927.9.6890 | 76.4007 | 26.1761 | 50.1408 | 39.3384 | 42.1910 | 53.9747 | 0.1495 | 0.0804 |
| Tb927.6.2800 | 308.9247 | 383.1228 | 443.7458 | 320.2217 | 360.6251 | 348.4545 | 0.1488 | 0.2662 |
| Tb927.5.900 | 86.3660 | 109.4637 | 85.2393 | 87.5003 | 81.9183 | 85.3277 | 0.1483 | 0.1465 |
| Tb927.11.11290 | 76.4007 | 228.4459 | 102.7886 | 125.7357 | 127.4968 | 117.8713 | 0.1477 | 0.0951 |
| Tb927.10.1900 | 730.7896 | 692.4766 | 516.4499 | 615.4433 | 562.0331 | 569.5128 | 0.1477 | 0.3031 |
| Tb927.3.1450 | 3.3218 | 21.4168 | 10.0282 | 13.2353 | 8.0070 | 11.1124 | 0.1472 | 0.0405 |
| Tb927.7.2510 | 1295.4906 | 1572.9452 | 1256.0263 | 1265.8131 | 1314.6956 | 1149.3443 | 0.1467 | 0.4208 |
| Tb927.10.1340 | 989.8877 | 1030.3862 | 1168.2799 | 917.6502 | 900.1769 | 1067.5884 | 0.1462 | 0.4104 |
| Tb927.10.15520 | 355.4295 | 366.4653 | 323.4080 | 315.8099 | 282.7104 | 346.4701 | 0.1458 | 0.2782 |
| Tb927.5.1470 | 1587.8064 | 1730.0018 | 1366.3360 | 1433.8284 | 1415.7075 | 1385.0868 | 0.1455 | 0.4914 |
| Tb927.7.5830 | 73.0790 | 168.9548 | 127.8590 | 123.8975 | 125.9570 | 87.7089 | 0.1455 | 0.1073 |
| Tb927.4.4720 | 966.6353 | 904.2650 | 1070.5054 | 915.4443 | 833.3488 | 912.8079 | 0.1445 | 0.4604 |
| Tb927.3.790 | 222.5586 | 190.3716 | 225.6335 | 153.6770 | 263.3087 | 159.5430 | 0.1444 | 0.1383 |
| Tb927.11.8580 | 3.3218 | 14.2779 | 2.5070 | 5.1471 | 6.7752 | 6.7468 | 0.1439 | 0.0316 |
| Tb927.7.7500 | 195.9845 | 161.8158 | 87.7463 | 155.8829 | 134.8879 | 109.9338 | 0.1439 | 0.1135 |
| Tb927.2.2270 | 159.4450 | 211.7884 | 228.1405 | 178.3094 | 193.4010 | 174.6241 | 0.1432 | 0.1974 |
| Tb927.4.4240 | 16.6089 | 38.0743 | 20.0563 | 32.7207 | 20.0176 | 15.8749 | 0.1423 | 0.0546 |
| Tb927.1.1420 | 594.5970 | 487.8272 | 528.9851 | 459.1927 | 520.1501 | 475.4539 | 0.1420 | 0.3393 |
| Tb927.7.1220 | 312.2465 | 233.2052 | 208.0842 | 243.3832 | 232.8203 | 202.0084 | 0.1417 | 0.1902 |
| Tb927.10.8870 | 514.8745 | 464.0307 | 386.0839 | 415.4426 | 394.1931 | 423.4635 | 0.1416 | 0.2978 |
| Tb927.8.5330 | 388.6472 | 399.7803 | 416.1684 | 334.5600 | 371.4038 | 387.3481 | 0.1414 | 0.3149 |
| Tb927.4.3610 | 19.9306 | 30.9354 | 25.0704 | 14.7059 | 26.1769 | 28.5749 | 0.1413 | 0.0591 |
| Tb927.2.6320 | 102.9749 | 164.1955 | 95.2675 | 84.9268 | 118.8739 | 126.6025 | 0.1408 | 0.1126 |
| Tb927.10.16180 | 358.7512 | 287.9370 | 416.1684 | 285.6627 | 361.2410 | 316.3078 | 0.1401 | 0.2100 |
| Tb927.10.10190 | 86.3660 | 57.1115 | 10.0282 | 56.9855 | 34.4919 | 46.4341 | 0.1397 | 0.0510 |
| Tb927.10.5970 | 242.4893 | 330.7706 | 273.2672 | 276.1039 | 227.2770 | 269.4768 | 0.1388 | 0.2095 |
| Tb927.11.4390 | 385.3254 | 257.0016 | 416.1684 | 398.5308 | 273.7794 | 287.7329 | 0.1380 | 0.1538 |
| Tb927.2.4340 | 96.3314 | 97.5654 | 90.2534 | 88.6032 | 70.2156 | 99.6151 | 0.1379 | 0.1223 |
| Tb927.4.650 | 195.9845 | 128.5008 | 268.2531 | 166.1770 | 183.5462 | 188.5147 | 0.1377 | 0.1293 |
| Tb927.7.580 | 1268.9164 | 725.7917 | 1188.3362 | 967.2827 | 952.8386 | 968.3702 | 0.1371 | 0.2052 |
| Tb927.11.14740 | 637.7800 | 713.8935 | 844.8720 | 677.9435 | 667.0486 | 658.4123 | 0.1370 | 0.3444 |
| Tb927.11.15850 | 39.8612 | 21.4168 | 50.1408 | 35.6619 | 35.7237 | 29.3686 | 0.1369 | 0.0706 |
| Tb927.2.4330 | 528.1616 | 556.8369 | 456.2810 | 491.9134 | 449.6265 | 459.9758 | 0.1367 | 0.3264 |
| Tb927.3.3720 | 109.6184 | 54.7318 | 95.2675 | 88.2356 | 69.9077 | 75.8027 | 0.1364 | 0.1010 |
| Tb927.11.5580 | 348.7859 | 304.5945 | 338.4502 | 267.6480 | 299.6483 | 333.3733 | 0.1364 | 0.2416 |
| Tb927.10.9320 | 93.0096 | 147.5380 | 102.7886 | 120.9563 | 79.7625 | 113.9026 | 0.1362 | 0.1109 |
| Tb927.1.4100 | 943.3829 | 1116.0534 | 1005.3224 | 943.0179 | 880.4672 | 972.7358 | 0.1358 | 0.4339 |
| Tb927.10.15320 | 179.3756 | 90.4265 | 185.5208 | 139.7064 | 107.1712 | 165.8929 | 0.1356 | 0.1037 |
| Tb927.7.4540 | 408.5778 | 375.9839 | 446.2528 | 348.1630 | 357.8534 | 414.7323 | 0.1352 | 0.2681 |
| Tb927.9.2875 | 455.0826 | 378.3635 | 388.5910 | 345.5894 | 363.7047 | 399.6511 | 0.1347 | 0.2759 |
| Tb927.7.1900 | 149.4797 | 242.7238 | 170.4786 | 157.3535 | 166.6082 | 192.4834 | 0.1337 | 0.1462 |
| Tb927.9.12830 | 494.9438 | 583.0130 | 516.4499 | 477.5752 | 398.8125 | 579.8315 | 0.1337 | 0.2166 |
| Tb927.10.1800 | 368.7166 | 226.0663 | 300.8446 | 270.2215 | 270.6998 | 270.2705 | 0.1329 | 0.1848 |
| Tb927.3.5400 | 338.8206 | 452.1325 | 358.5065 | 396.6925 | 324.9013 | 331.3890 | 0.1318 | 0.2142 |
| Tb927.7.2070 | 199.3062 | 190.3716 | 188.0279 | 184.1918 | 155.5215 | 187.3241 | 0.1315 | 0.1842 |
| Tb927.7.2270 | 631.1364 | 687.7174 | 990.2802 | 701.1053 | 717.2467 | 694.9247 | 0.1310 | 0.2197 |
| Tb927.11.1920 | 63.1136 | 109.4637 | 72.7041 | 71.3238 | 95.4686 | 58.7372 | 0.1308 | 0.0903 |
| Tb927.11.7700 | 475.0132 | 240.3441 | 320.9009 | 310.6628 | 337.8358 | 291.7017 | 0.1305 | 0.1421 |
| Tb927.10.8720 | 89.6878 | 266.5202 | 220.6194 | 118.0151 | 201.7160 | 210.7396 | 0.1304 | 0.0828 |
| Tb927.8.5270 | 365.3948 | 387.8821 | 601.6892 | 381.2513 | 449.6265 | 411.1604 | 0.1292 | 0.1689 |
| Tb927.9.10010 | 298.9594 | 240.3441 | 147.9153 | 203.6772 | 204.1797 | 217.0895 | 0.1284 | 0.1298 |
| Tb927.6.4650 | 534.8051 | 473.5493 | 817.2945 | 480.1487 | 618.0825 | 573.4815 | 0.1283 | 0.1611 |
| Tb927.11.280 | 391.9690 | 418.8175 | 398.6191 | 358.4571 | 363.7047 | 386.9512 | 0.1270 | 0.2942 |
| Tb927.9.2861 | 415.2213 | 447.3732 | 401.1262 | 375.7366 | 372.6357 | 410.7636 | 0.1263 | 0.2849 |
| Tb927.8.3340 | 541.4486 | 485.4475 | 340.9572 | 406.2514 | 456.4017 | 386.1574 | 0.1263 | 0.1840 |
| Tb927.10.3760 | 63.1136 | 21.4168 | 77.7182 | 56.9855 | 45.8865 | 44.8467 | 0.1261 | 0.0613 |
| Tb927.11.10590 | 315.5682 | 287.9370 | 62.6760 | 206.2507 | 222.0416 | 180.5772 | 0.1257 | 0.0651 |
| Tb927.9.8350 | 195.9845 | 330.7706 | 130.3660 | 193.3830 | 162.2967 | 248.8394 | 0.1244 | 0.0910 |
| Tb927.7.1450 | 112.9402 | 61.8708 | 72.7041 | 78.3091 | 72.0634 | 73.8184 | 0.1228 | 0.0949 |
| Tb927.10.13750 | 89.6878 | 78.5283 | 90.2534 | 85.2944 | 81.3023 | 70.2465 | 0.1222 | 0.1097 |
| Tb927.9.12310 | 56.4701 | 118.9822 | 127.8590 | 90.8091 | 108.0951 | 82.9465 | 0.1220 | 0.0884 |
| Tb927.4.2540 | 119.5837 | 118.9822 | 285.8024 | 150.7358 | 191.8612 | 140.8899 | 0.1219 | 0.0832 |

| | | | | | | | | |
|---|---|---|---|---|---|---|---|---|
| Tb927.5.309b | 192.6627 | 249.8627 | 348.4783 | 244.4861 | 237.1318 | 249.6331 | 0.1217 | 0.1414 |
| Tb927.10.2870 | 142.8361 | 183.2327 | 137.8871 | 121.3239 | 140.7393 | 165.8929 | 0.1217 | 0.1269 |
| Tb927.3.5380 | 342.1424 | 416.4378 | 589.1540 | 388.2366 | 441.6195 | 413.5417 | 0.1215 | 0.1610 |
| Tb927.1.1270 | 205.9498 | 204.6495 | 275.7742 | 196.6918 | 206.3354 | 230.1863 | 0.1202 | 0.1613 |
| Tb927.11.11640 | 262.4199 | 138.0194 | 122.8449 | 132.3534 | 188.4736 | 155.9711 | 0.1200 | 0.0927 |
| Tb927.2.4850 | 365.3948 | 497.3458 | 426.1965 | 408.0896 | 390.4975 | 393.6980 | 0.1198 | 0.2304 |
| Tb927.8.6380 | 39.8612 | 140.3990 | 60.1689 | 76.1032 | 93.9288 | 53.5779 | 0.1188 | 0.0571 |
| Tb927.11.9000 | 9.9653 | 16.6575 | 20.0563 | 13.2353 | 18.7858 | 11.5093 | 0.1187 | 0.0411 |
| Tb927.11.17000 | 315.5682 | 390.2618 | 188.0279 | 250.3685 | 281.7865 | 291.3048 | 0.1182 | 0.1166 |
| Tb927.11.3570 | 33.2177 | 11.8982 | 42.6197 | 32.3531 | 19.0937 | 28.9717 | 0.1171 | 0.0455 |
| Tb927.8.7180 | 39.8612 | 85.6672 | 70.1971 | 63.9708 | 50.8140 | 68.6590 | 0.1142 | 0.0733 |
| Tb927.10.9660 | 342.1424 | 321.2521 | 315.8868 | 332.7217 | 293.4891 | 277.0174 | 0.1141 | 0.2018 |
| Tb927.2.4950 | 870.3039 | 709.1342 | 889.9986 | 759.5614 | 696.6131 | 822.3209 | 0.1141 | 0.2555 |
| Tb927.3.5230 | 707.5372 | 832.8757 | 631.7737 | 704.7818 | 650.7266 | 654.0467 | 0.1139 | 0.2547 |
| Tb927.6.4170 | 853.6951 | 464.0307 | 679.4074 | 702.5759 | 553.4102 | 583.4033 | 0.1138 | 0.1383 |
| Tb927.8.7930 | 212.5933 | 221.3070 | 210.5912 | 199.2654 | 185.0860 | 212.7239 | 0.1118 | 0.1679 |
| Tb927.10.15740 | 89.6878 | 73.7690 | 97.7745 | 81.6179 | 70.5236 | 89.2964 | 0.1118 | 0.0951 |
| Tb927.9.5170 | 93.0096 | 130.8805 | 137.8871 | 98.1621 | 120.7216 | 118.6650 | 0.1114 | 0.1065 |
| Tb927.10.8380 | 33.2177 | 33.3150 | 40.1126 | 42.2796 | 23.0973 | 33.7342 | 0.1104 | 0.0544 |
| Tb927.10.2550 | 136.1926 | 195.1309 | 213.0983 | 225.3684 | 153.6737 | 127.7931 | 0.1104 | 0.0923 |
| Tb927.7.5610 | 59.7919 | 88.0469 | 97.7745 | 70.5885 | 93.6209 | 65.0872 | 0.1103 | 0.0819 |
| Tb927.10.12730 | 73.0790 | 99.9451 | 77.7182 | 100.3680 | 79.7625 | 53.1810 | 0.1094 | 0.0732 |
| Tb927.6.3920 | 96.3314 | 92.8061 | 20.0563 | 72.7944 | 62.5166 | 57.5466 | 0.1091 | 0.0487 |
| Tb927.9.10070 | 225.8804 | 109.4637 | 348.4783 | 193.7507 | 238.9796 | 200.8177 | 0.1087 | 0.0732 |
| Tb927.11.11080 | 445.1173 | 447.3732 | 441.2388 | 396.6925 | 424.0655 | 416.3198 | 0.1084 | 0.2572 |
| Tb927.10.580 | 222.5586 | 271.2795 | 57.6619 | 188.6036 | 158.2932 | 164.3054 | 0.1078 | 0.0561 |
| Tb927.5.4020 | 312.2465 | 271.2795 | 203.0701 | 261.7656 | 230.6646 | 234.1551 | 0.1073 | 0.1394 |
| Tb927.11.2860 | 172.7321 | 221.3070 | 193.0420 | 180.1477 | 171.5356 | 196.4521 | 0.1068 | 0.1420 |
| Tb927.6.2090 | 338.8206 | 414.0582 | 431.2106 | 398.1631 | 380.6427 | 325.4359 | 0.1061 | 0.1756 |
| Tb927.11.8490 | 9.9653 | 11.8982 | 2.5070 | 4.7794 | 10.1628 | 7.5406 | 0.1061 | 0.0255 |
| Tb927.7.4460 | 684.2848 | 623.4669 | 478.8443 | 484.5605 | 617.7745 | 554.0347 | 0.1053 | 0.1656 |
| Tb927.7.4780 | 29.8959 | 49.9725 | 7.5211 | 31.6178 | 29.5645 | 20.2405 | 0.1046 | 0.0362 |
| Tb927.6.2160 | 1511.4057 | 1232.6560 | 1561.8850 | 1308.8280 | 1335.6371 | 1356.5120 | 0.1041 | 0.2894 |
| Tb927.11.290 | 235.8457 | 233.2052 | 170.4786 | 202.2066 | 204.4877 | 186.5303 | 0.1039 | 0.1346 |
| Tb927.5.4360 | 182.6974 | 195.1309 | 172.9857 | 155.1476 | 184.1621 | 173.4335 | 0.1037 | 0.1357 |
| Tb927.7.3020 | 39.8612 | 33.3150 | 7.5211 | 30.1472 | 16.0141 | 28.1780 | 0.1036 | 0.0357 |
| Tb927.11.15770 | 79.7225 | 190.3716 | 188.0279 | 163.2359 | 124.1092 | 143.2712 | 0.1035 | 0.0760 |
| Tb927.7.5200 | 431.8302 | 368.8450 | 629.2666 | 365.8101 | 441.3115 | 525.4599 | 0.1029 | 0.1135 |
| Tb927.7.2860 | 3.3218 | 2.3796 | 5.0141 | 2.9412 | 1.5398 | 5.5562 | 0.1022 | 0.0176 |
| Tb927.2.4670 | 1182.5504 | 1520.5931 | 1175.8010 | 1333.0928 | 1181.9634 | 1106.0851 | 0.1013 | 0.2118 |
| Tb927.11.9090 | 179.3756 | 128.5008 | 175.4927 | 140.8093 | 160.4489 | 147.2399 | 0.1002 | 0.1126 |
| Tb927.7.6020 | 249.1328 | 159.4362 | 57.6619 | 144.8534 | 135.5039 | 151.6055 | 0.1002 | 0.0545 |
| Tb927.5.2580 | 408.5778 | 352.1874 | 426.1965 | 361.3983 | 403.7400 | 340.1202 | 0.1001 | 0.1756 |
| Tb927.9.12440 | 229.2022 | 166.5751 | 250.7038 | 192.2801 | 205.7195 | 203.5959 | 0.0992 | 0.1211 |
| Tb927.11.15180 | 149.4797 | 204.6495 | 371.0417 | 206.2507 | 209.4151 | 265.1112 | 0.0982 | 0.0747 |
| Tb927.9.9120 | 23.2524 | 52.3522 | 25.0704 | 37.1325 | 23.7132 | 34.5280 | 0.0980 | 0.0435 |
| Tb927.8.8070 | 475.0132 | 373.6042 | 416.1684 | 380.1484 | 360.0092 | 437.7509 | 0.0976 | 0.1640 |
| Tb927.11.2670 | 46.5048 | 92.8061 | 40.1126 | 70.5885 | 41.8830 | 56.7528 | 0.0969 | 0.0500 |
| Tb927.5.720 | 305.6029 | 359.3264 | 368.5347 | 340.8100 | 297.4926 | 332.1827 | 0.0968 | 0.1665 |
| Tb927.11.10770 | 46.5048 | 23.7964 | 27.5774 | 28.6766 | 24.9450 | 36.5123 | 0.0957 | 0.0448 |
| Tb927.9.12820 | 63.1136 | 152.2973 | 87.7463 | 90.0738 | 106.5553 | 90.0902 | 0.0957 | 0.0642 |
| Tb927.10.4600 | 46.5048 | 59.4911 | 20.0563 | 48.5296 | 28.9486 | 40.4810 | 0.0955 | 0.0434 |
| Tb927.11.14380 | 186.0192 | 116.6026 | 220.6194 | 140.4417 | 173.6913 | 174.2273 | 0.0953 | 0.0859 |
| Tb927.5.2640 | 388.6472 | 285.5574 | 310.8728 | 266.9127 | 354.7738 | 296.0673 | 0.0945 | 0.1227 |
| Tb927.7.5620 | 86.3660 | 168.9548 | 77.7182 | 102.2062 | 94.2368 | 117.8713 | 0.0941 | 0.0642 |
| Tb927.5.2500 | 893.5563 | 968.5155 | 952.6746 | 887.8707 | 876.4637 | 877.8831 | 0.0938 | 0.3155 |
| Tb927.11.7950 | 269.0634 | 168.9548 | 288.3094 | 252.2067 | 203.2558 | 223.4395 | 0.0926 | 0.0959 |
| Tb927.7.3030 | 401.9343 | 368.8450 | 335.9432 | 365.4424 | 325.5173 | 344.8827 | 0.0915 | 0.1657 |
| Tb927.11.3820 | 421.8649 | 390.2618 | 388.5910 | 349.2659 | 360.6251 | 415.5260 | 0.0913 | 0.1651 |
| Tb927.5.3895 | 594.5970 | 594.9112 | 536.5062 | 566.1784 | 535.8562 | 516.7287 | 0.0912 | 0.2169 |
| Tb927.11.13240 | 162.7668 | 85.6672 | 120.3378 | 129.7799 | 102.2438 | 110.7276 | 0.0909 | 0.0742 |
| Tb927.10.11760 | 109.6184 | 95.1858 | 72.7041 | 72.0591 | 84.3820 | 102.7901 | 0.0905 | 0.0706 |
| Tb927.8.2540 | 421.8649 | 516.3829 | 646.8159 | 499.2664 | 514.6068 | 481.0101 | 0.0901 | 0.1408 |
| Tb927.10.7220 | 441.7955 | 425.9564 | 423.6895 | 393.7513 | 434.5363 | 383.3793 | 0.0900 | 0.1823 |
| Tb927.7.4050 | 607.8841 | 552.0776 | 559.0696 | 538.9724 | 499.2086 | 575.0690 | 0.0892 | 0.1983 |
| Tb927.9.9000 | 757.3637 | 678.1988 | 779.6890 | 629.0463 | 765.5969 | 685.3997 | 0.0891 | 0.1902 |
| Tb927.4.1030 | 255.7763 | 273.6592 | 313.3798 | 253.6773 | 253.4538 | 287.7329 | 0.0891 | 0.1361 |
| Tb927.8.6040 | 46.5048 | 145.1583 | 152.9293 | 84.1915 | 101.3199 | 141.6837 | 0.0890 | 0.0474 |
| Tb927.5.950 | 119.5837 | 71.3893 | 95.2675 | 100.3680 | 80.0705 | 86.1214 | 0.0889 | 0.0714 |
| Tb927.11.10270 | 587.9534 | 635.3652 | 466.3092 | 544.8548 | 521.3820 | 521.8880 | 0.0886 | 0.1644 |
| Tb927.10.12450 | 288.9941 | 347.4281 | 147.9153 | 273.1627 | 227.5849 | 236.5363 | 0.0883 | 0.0730 |
| Tb927.3.1220 | 647.7453 | 594.9112 | 518.9570 | 555.5166 | 590.0578 | 506.8068 | 0.0882 | 0.1741 |
| Tb927.4.2360 | 99.6531 | 38.0743 | 97.7745 | 83.4562 | 69.9077 | 66.2778 | 0.0881 | 0.0506 |
| Tb927.8.6250 | 83.0443 | 133.2601 | 97.7745 | 84.9268 | 113.9464 | 98.8214 | 0.0879 | 0.0720 |

| | | | | | | | | |
|---|---|---|---|---|---|---|---|---|
| Tb927.8.3330 | 112.9402 | 64.2504 | 50.1408 | 57.7208 | 63.4405 | 90.0902 | 0.0879 | 0.0506 |
| Tb927.11.16570 | 136.1926 | 140.3990 | 67.6900 | 124.2651 | 100.7040 | 98.0276 | 0.0869 | 0.0626 |
| Tb927.6.880 | 34008.2892 | 34069.3752 | 33942.7935 | 31500.4752 | 32236.0643 | 32343.9602 | 0.0865 | 0.7695 |
| Tb927.1.4220 | 445.1173 | 699.6156 | 631.7737 | 560.2960 | 521.6899 | 599.6751 | 0.0861 | 0.1245 |
| Tb927.10.12200 | 1807.0433 | 1703.8257 | 1642.1102 | 1860.6681 | 1462.5180 | 1528.7549 | 0.0860 | 0.2037 |
| Tb927.8.7440 | 142.8361 | 176.0937 | 95.2675 | 147.4270 | 96.3925 | 146.8430 | 0.0858 | 0.0640 |
| Tb927.6.5095 | 66.4354 | 121.3619 | 125.3519 | 69.1179 | 119.1818 | 109.5370 | 0.0845 | 0.0547 |
| Tb927.11.1560 | 342.1424 | 195.1309 | 280.7883 | 228.6773 | 271.3157 | 266.6987 | 0.0840 | 0.0911 |
| Tb927.6.5080 | 36.5395 | 4.7593 | 72.7041 | 38.2354 | 32.6441 | 36.5123 | 0.0839 | 0.0266 |
| Tb927.11.9170 | 959.9918 | 785.2828 | 915.0690 | 842.2823 | 825.6498 | 836.2114 | 0.0835 | 0.2149 |
| Tb927.9.1470 | 6.6435 | 35.6947 | 17.5493 | 16.9118 | 22.7893 | 18.2562 | 0.0820 | 0.0277 |
| Tb927.2.4680 | 604.5623 | 697.2359 | 669.3793 | 606.6197 | 625.1656 | 636.1874 | 0.0819 | 0.2046 |
| Tb927.11.1770 | 29.8959 | 21.4168 | 27.5774 | 35.6619 | 17.8619 | 20.6374 | 0.0818 | 0.0338 |
| Tb927.3.4730 | 202.6280 | 135.6398 | 228.1405 | 190.0742 | 189.3975 | 153.9867 | 0.0815 | 0.0802 |
| Tb927.11.9890 | 707.5372 | 623.4669 | 581.6329 | 599.2668 | 589.4419 | 612.7719 | 0.0815 | 0.1883 |
| Tb927.5.1940 | 19.9306 | 49.9725 | 52.6478 | 48.5296 | 32.9521 | 36.5123 | 0.0796 | 0.0383 |
| Tb927.10.3150 | 169.4103 | 180.8530 | 275.7742 | 170.9565 | 199.8682 | 224.2333 | 0.0789 | 0.0772 |
| Tb927.9.3100 | 288.9941 | 171.3344 | 215.6053 | 211.3978 | 196.7886 | 226.6145 | 0.0789 | 0.0859 |
| Tb927.3.1210 | 186.0192 | 259.3813 | 233.1546 | 209.1919 | 208.7992 | 228.9957 | 0.0788 | 0.1019 |
| Tb927.4.3700 | 637.7800 | 528.2812 | 676.9004 | 571.6931 | 617.4665 | 553.6379 | 0.0780 | 0.1499 |
| Tb927.7.1700 | 129.5491 | 242.7238 | 203.0701 | 182.3536 | 153.3658 | 213.9146 | 0.0780 | 0.0687 |
| Tb927.1.650 | 119.5837 | 237.9645 | 188.0279 | 207.7213 | 139.5074 | 173.8304 | 0.0780 | 0.0626 |
| Tb927.6.2200 | 53.1483 | 19.0372 | 40.1126 | 27.2060 | 31.7202 | 46.0373 | 0.0768 | 0.0340 |
| Tb927.4.1430 | 538.1269 | 559.2165 | 486.3655 | 456.2516 | 560.1853 | 485.3757 | 0.0757 | 0.1360 |
| Tb927.7.5760 | 109.6184 | 149.9176 | 60.1689 | 91.9121 | 108.7111 | 103.1870 | 0.0747 | 0.0492 |
| Tb927.11.8290 | 438.4737 | 644.8838 | 473.8303 | 527.9430 | 484.7343 | 472.2789 | 0.0741 | 0.1087 |
| Tb927.3.1100 | 89.6878 | 171.3344 | 200.5631 | 181.6183 | 139.5074 | 121.0463 | 0.0738 | 0.0523 |
| Tb927.3.5630 | 558.0575 | 516.3829 | 554.0555 | 497.0605 | 546.6350 | 501.6475 | 0.0734 | 0.1600 |
| Tb927.9.8250 | 574.6663 | 380.7432 | 463.8021 | 510.2959 | 369.5560 | 463.9446 | 0.0733 | 0.0906 |
| Tb927.9.7070 | 285.6723 | 449.7529 | 333.4361 | 346.3247 | 324.2854 | 351.6295 | 0.0725 | 0.0935 |
| Tb927.5.910 | 112.9402 | 99.9451 | 62.6760 | 95.2209 | 77.9147 | 87.3121 | 0.0719 | 0.0537 |
| Tb927.11.8860 | 49.8266 | 104.7044 | 17.5493 | 41.5443 | 66.5201 | 56.3560 | 0.0717 | 0.0282 |
| Tb927.4.4570 | 69.7572 | 133.2601 | 155.4364 | 115.0739 | 116.1022 | 113.9026 | 0.0712 | 0.0539 |
| Tb927.10.6850 | 790.5814 | 792.4217 | 814.7875 | 716.1789 | 795.4693 | 771.9180 | 0.0706 | 0.1834 |
| Tb927.10.5890 | 325.5335 | 375.9839 | 373.5487 | 379.4131 | 333.5243 | 314.3234 | 0.0700 | 0.1101 |
| Tb927.5.660 | 1657.5636 | 1199.3410 | 1105.6040 | 1326.4751 | 1254.6427 | 1184.6660 | 0.0695 | 0.1127 |
| Tb927.9.2580 | 99.6531 | 142.7787 | 132.8730 | 98.8974 | 140.4313 | 120.6494 | 0.0693 | 0.0591 |
| Tb927.7.4230 | 205.9498 | 356.9467 | 70.1971 | 193.0154 | 224.5053 | 186.5303 | 0.0691 | 0.0352 |
| Tb927.10.10870 | 342.1424 | 292.6963 | 368.5347 | 312.8687 | 367.0923 | 275.0330 | 0.0689 | 0.0910 |
| Tb927.10.1750 | 63.1136 | 99.9451 | 117.8308 | 98.5297 | 84.0740 | 88.5027 | 0.0672 | 0.0506 |
| Tb927.10.15100 | 69.7572 | 88.0469 | 75.2112 | 69.1179 | 78.2227 | 76.1996 | 0.0670 | 0.0533 |
| Tb927.11.13300 | 13.2871 | 64.2504 | 40.1126 | 56.2502 | 31.7202 | 26.1936 | 0.0668 | 0.0255 |
| Tb927.11.4710 | 298.9594 | 283.1777 | 541.5203 | 327.5746 | 364.3207 | 383.3793 | 0.0666 | 0.0616 |
| Tb927.10.10910 | 23.2524 | 30.9354 | 20.0563 | 24.2648 | 25.8689 | 21.0343 | 0.0662 | 0.0300 |
| Tb927.6.3790 | 109.6184 | 176.0937 | 82.7323 | 125.0004 | 99.7801 | 128.9837 | 0.0654 | 0.0458 |
| Tb927.11.7510 | 192.6627 | 145.1583 | 205.5772 | 168.7506 | 199.5603 | 149.2243 | 0.0653 | 0.0651 |
| Tb927.11.3540 | 29.8959 | 47.5929 | 10.0282 | 22.0589 | 42.1910 | 19.4468 | 0.0649 | 0.0226 |
| Tb927.10.1520 | 116.2620 | 159.4362 | 198.0560 | 183.0889 | 130.2685 | 142.8743 | 0.0644 | 0.0545 |
| Tb927.10.15250 | 69.7572 | 30.9354 | 35.0985 | 51.8384 | 30.7963 | 45.2435 | 0.0627 | 0.0304 |
| Tb927.7.2310 | 524.8398 | 375.9839 | 589.1540 | 499.6341 | 490.8936 | 433.3853 | 0.0627 | 0.0832 |
| Tb927.10.11840 | 710.8589 | 468.7900 | 556.5625 | 518.0165 | 608.8436 | 527.8411 | 0.0624 | 0.0882 |
| Tb927.3.3050 | 199.3062 | 252.2424 | 70.1971 | 193.3830 | 152.1339 | 153.9867 | 0.0617 | 0.0353 |
| Tb927.8.4010 | 212.5933 | 221.3070 | 258.2250 | 215.8096 | 237.7477 | 211.1364 | 0.0614 | 0.0831 |
| Tb927.11.13860 | 59.7919 | 69.0097 | 110.3097 | 71.6914 | 79.1466 | 80.1683 | 0.0604 | 0.0422 |
| Tb927.3.2560 | 36.5395 | 9.5186 | 22.5633 | 21.3236 | 32.0282 | 11.1124 | 0.0600 | 0.0194 |
| Tb927.11.2360 | 425.1867 | 359.3264 | 431.2106 | 381.6189 | 416.3665 | 366.3138 | 0.0587 | 0.0970 |
| Tb927.8.5290 | 149.4797 | 118.9822 | 147.9153 | 100.0003 | 163.5285 | 134.9368 | 0.0586 | 0.0472 |
| Tb927.7.4830 | 202.6280 | 283.1777 | 218.1123 | 232.7214 | 214.9584 | 232.1707 | 0.0584 | 0.0725 |
| Tb927.7.730 | 132.8708 | 295.0760 | 120.3378 | 167.6476 | 163.8365 | 198.0396 | 0.0583 | 0.0384 |
| Tb927.11.5880 | 119.5837 | 26.1761 | 77.7182 | 65.0738 | 68.9838 | 77.7871 | 0.0583 | 0.0274 |
| Tb927.10.7190 | 59.7919 | 61.8708 | 228.1405 | 117.6475 | 87.7696 | 132.9525 | 0.0549 | 0.0253 |
| Tb927.6.1960 | 112.9402 | 147.5380 | 85.2393 | 106.2504 | 106.8633 | 120.6494 | 0.0543 | 0.0445 |
| Tb927.10.13000 | 900.1999 | 899.5058 | 1057.9702 | 942.6503 | 920.5025 | 892.5674 | 0.0540 | 0.1270 |
| Tb927.7.7390 | 132.8708 | 121.3619 | 130.3660 | 108.0886 | 139.5074 | 122.2369 | 0.0532 | 0.0504 |
| Tb927.7.3180 | 1564.5540 | 918.5429 | 1251.0122 | 1124.2685 | 1153.3228 | 1313.2528 | 0.0530 | 0.0697 |
| Tb927.9.12430 | 53.1483 | 83.2876 | 57.6619 | 36.0295 | 78.2227 | 73.8184 | 0.0529 | 0.0276 |
| Tb927.10.7210 | 23.2524 | 66.6301 | 32.5915 | 38.2354 | 39.4193 | 42.4654 | 0.0519 | 0.0253 |
| Tb927.7.4450 | 139.5144 | 69.0097 | 90.2534 | 89.7062 | 129.6526 | 65.8809 | 0.0519 | 0.0305 |
| Tb927.5.1310 | 445.1173 | 345.0485 | 225.6335 | 301.4716 | 353.5419 | 319.8797 | 0.0518 | 0.0495 |
| Tb927.10.9050 | 312.2465 | 326.0113 | 117.8308 | 194.8536 | 282.0944 | 251.2206 | 0.0512 | 0.0336 |
| Tb927.11.940 | 59.7919 | 7.1389 | 65.1830 | 45.2207 | 55.4334 | 25.7967 | 0.0510 | 0.0170 |
| Tb927.8.8300 | 59.7919 | 2.3796 | 85.2393 | 49.6325 | 38.1875 | 53.9747 | 0.0505 | 0.0151 |
| Tb927.5.2080 | 215.9151 | 118.9822 | 215.6053 | 159.9270 | 194.3249 | 174.6241 | 0.0496 | 0.0422 |
| Tb927.9.5490 | 96.3314 | 168.9548 | 283.2953 | 179.7800 | 212.4947 | 140.8899 | 0.0494 | 0.0309 |

| | | | | | | | | |
|---|---|---|---|---|---|---|---|---|
| Tb927.10.9650 | 86.3660 | 64.2504 | 95.2675 | 85.2944 | 99.1642 | 52.3872 | 0.0489 | 0.0303 |
| Tb927.10.15160 | 205.9498 | 145.1583 | 270.7602 | 230.1478 | 180.7745 | 190.1022 | 0.0480 | 0.0419 |
| Tb927.11.7550 | 53.1483 | 61.8708 | 223.1264 | 125.0004 | 81.6103 | 122.2369 | 0.0478 | 0.0211 |
| Tb927.11.740 | 69.7572 | 54.7318 | 67.6900 | 74.6326 | 66.8280 | 43.6560 | 0.0475 | 0.0290 |
| Tb927.10.5810 | 159.4450 | 147.5380 | 132.8730 | 155.5152 | 126.8809 | 142.0805 | 0.0474 | 0.0480 |
| Tb927.8.2990 | 99.6531 | 59.4911 | 75.2112 | 97.0592 | 62.2086 | 65.4840 | 0.0474 | 0.0304 |
| Tb927.6.2600 | 49.8266 | 69.0097 | 32.5915 | 39.7060 | 22.7893 | 84.5340 | 0.0467 | 0.0182 |
| Tb927.4.2380 | 1906.6964 | 1627.6771 | 1529.2935 | 1697.7999 | 1669.1614 | 1528.3580 | 0.0457 | 0.1035 |
| Tb927.11.6090 | 584.6317 | 340.2892 | 343.4643 | 426.8397 | 406.5116 | 388.5387 | 0.0446 | 0.0457 |
| Tb927.9.14120 | 162.7668 | 97.5654 | 122.8449 | 132.3534 | 126.2650 | 109.1401 | 0.0445 | 0.0376 |
| Tb927.6.2630 | 202.6280 | 142.7787 | 57.6619 | 114.7063 | 134.2720 | 138.9056 | 0.0444 | 0.0255 |
| Tb927.6.1620 | 156.1232 | 202.2698 | 105.2956 | 172.0594 | 103.4757 | 175.0210 | 0.0435 | 0.0303 |
| Tb927.7.7410 | 568.0228 | 523.5219 | 371.0417 | 480.1487 | 480.4228 | 454.8165 | 0.0427 | 0.0564 |
| Tb927.10.2530 | 365.3948 | 264.1406 | 188.0279 | 307.3540 | 237.1318 | 244.8707 | 0.0420 | 0.0372 |
| Tb927.3.2100 | 126.2273 | 61.8708 | 30.0845 | 59.5590 | 68.0599 | 81.3590 | 0.0418 | 0.0197 |
| Tb927.11.8700 | 129.5491 | 128.5008 | 122.8449 | 108.8239 | 129.3446 | 131.7618 | 0.0410 | 0.0399 |
| Tb927.10.14330 | 116.2620 | 128.5008 | 172.9857 | 118.0151 | 113.9464 | 176.2116 | 0.0399 | 0.0309 |
| Tb927.11.3930 | 46.5048 | 216.5477 | 122.8449 | 115.8092 | 124.7252 | 138.5087 | 0.0396 | 0.0202 |
| Tb927.3.2310 | 192.6627 | 88.0469 | 223.1264 | 138.6034 | 175.5391 | 174.2273 | 0.0394 | 0.0269 |
| Tb927.2.5440 | 302.2811 | 257.0016 | 280.7883 | 237.8685 | 286.7139 | 290.9079 | 0.0384 | 0.0492 |
| Tb927.11.11030 | 102.9749 | 273.6592 | 200.5631 | 240.4420 | 147.2065 | 178.5929 | 0.0384 | 0.0253 |
| Tb927.11.14810 | 754.0420 | 892.3668 | 614.2244 | 761.0320 | 786.5384 | 654.4436 | 0.0383 | 0.0544 |
| Tb927.11.6590 | 169.4103 | 147.5380 | 127.8590 | 166.5447 | 146.2826 | 118.2682 | 0.0383 | 0.0348 |
| Tb927.1.4340 | 551.4139 | 552.0776 | 711.9989 | 594.8550 | 588.8259 | 587.7689 | 0.0381 | 0.0643 |
| Tb927.10.6010 | 16.6089 | 9.5186 | 25.0704 | 9.1912 | 14.4743 | 26.1936 | 0.0380 | 0.0123 |
| Tb927.11.5260 | 288.9941 | 323.6317 | 298.3376 | 315.4423 | 287.0218 | 286.9392 | 0.0378 | 0.0559 |
| Tb927.1.3050 | 16.6089 | 30.9354 | 47.6337 | 24.2648 | 43.4228 | 26.1936 | 0.0378 | 0.0156 |
| Tb927.11.13950 | 63.1136 | 47.5929 | 37.6056 | 43.7501 | 55.4334 | 43.6560 | 0.0374 | 0.0222 |
| Tb927.9.7540 | 172.7321 | 147.5380 | 105.2956 | 119.4857 | 136.7357 | 155.9711 | 0.0374 | 0.0323 |
| Tb927.10.3210 | 186.0192 | 116.6026 | 142.9012 | 166.1770 | 146.8985 | 117.4744 | 0.0374 | 0.0316 |
| Tb927.9.1970 | 149.4797 | 190.3716 | 200.5631 | 155.1476 | 194.6328 | 179.7835 | 0.0372 | 0.0384 |
| Tb927.11.1840 | 219.2369 | 185.6123 | 418.6754 | 297.0598 | 292.5652 | 214.3114 | 0.0371 | 0.0271 |
| Tb927.11.11700 | 215.9151 | 178.4734 | 180.5068 | 157.7211 | 191.2452 | 209.5490 | 0.0355 | 0.0372 |
| Tb927.3.1390 | 119.5837 | 97.5654 | 77.7182 | 97.4268 | 74.8351 | 113.9026 | 0.0352 | 0.0255 |
| Tb927.4.2270 | 475.0132 | 449.7529 | 335.9432 | 480.8840 | 386.8020 | 359.9638 | 0.0350 | 0.0411 |
| Tb927.10.5200 | 149.4797 | 173.7141 | 117.8308 | 155.1476 | 130.8844 | 144.8587 | 0.0348 | 0.0334 |
| Tb927.9.10560 | 621.1711 | 323.6317 | 398.6191 | 423.5309 | 418.8302 | 461.5633 | 0.0346 | 0.0345 |
| Tb927.3.5040 | 209.2716 | 266.5202 | 313.3798 | 266.9127 | 249.4503 | 259.1581 | 0.0343 | 0.0411 |
| Tb927.8.5600 | 770.6508 | 794.8014 | 1158.2518 | 923.1649 | 905.7202 | 835.4177 | 0.0341 | 0.0459 |
| Tb927.2.2910 | 395.2907 | 444.9936 | 300.8446 | 354.7806 | 396.0409 | 363.5357 | 0.0336 | 0.0428 |
| Tb927.5.3170 | 16.6089 | 102.3247 | 95.2675 | 53.6767 | 93.0049 | 65.0872 | 0.0332 | 0.0141 |
| Tb927.6.3320 | 146.1579 | 71.3893 | 32.5915 | 99.6327 | 85.9218 | 55.9591 | 0.0332 | 0.0151 |
| Tb927.8.8120 | 96.3314 | 21.4168 | 127.8590 | 76.8385 | 92.3890 | 69.8497 | 0.0324 | 0.0144 |
| Tb927.10.1950 | 13.2871 | 26.1761 | 25.0704 | 26.1030 | 13.8584 | 24.2093 | 0.0322 | 0.0126 |
| Tb927.9.14220 | 282.3505 | 290.3167 | 396.1121 | 300.0010 | 325.5173 | 326.2296 | 0.0298 | 0.0372 |
| Tb927.8.2810 | 338.8206 | 409.2989 | 511.4358 | 400.0014 | 424.0655 | 415.9229 | 0.0290 | 0.0383 |
| Tb927.4.4810 | 312.2465 | 337.9096 | 260.7320 | 289.3392 | 265.1564 | 338.5327 | 0.0289 | 0.0351 |
| Tb927.11.4920 | 142.8361 | 147.5380 | 122.8449 | 114.3386 | 163.8365 | 126.2056 | 0.0289 | 0.0255 |
| Tb927.3.2280 | 378.6819 | 349.8078 | 376.0558 | 318.3834 | 420.0620 | 343.2952 | 0.0279 | 0.0365 |
| Tb927.7.3400 | 215.9151 | 278.4184 | 155.4364 | 209.1919 | 236.8238 | 192.0865 | 0.0273 | 0.0254 |
| Tb927.7.1200 | 318.8900 | 471.1697 | 278.2813 | 322.7952 | 396.3488 | 332.1827 | 0.0268 | 0.0273 |
| Tb927.7.3610 | 179.3756 | 195.1309 | 170.4786 | 177.9418 | 192.1691 | 165.0992 | 0.0268 | 0.0308 |
| Tb927.10.7320 | 83.0443 | 61.8708 | 55.1548 | 69.8532 | 60.3608 | 64.2934 | 0.0265 | 0.0184 |
| Tb927.8.2650 | 554.7357 | 295.0760 | 328.4220 | 399.2661 | 372.9436 | 377.0294 | 0.0263 | 0.0255 |
| Tb927.5.850 | 308.9247 | 461.6511 | 205.5772 | 296.6922 | 331.6765 | 331.7858 | 0.0261 | 0.0221 |
| Tb927.1.3840 | 86.3660 | 69.0097 | 52.6478 | 53.3090 | 71.1395 | 78.1840 | 0.0261 | 0.0170 |
| Tb927.5.4330 | 627.8147 | 747.2085 | 496.3936 | 632.7227 | 578.6631 | 627.8531 | 0.0259 | 0.0357 |
| Tb927.7.2650 | 33.2177 | 45.2133 | 5.0141 | 38.2354 | 26.4848 | 17.0655 | 0.0258 | 0.0084 |
| Tb927.9.12630 | 3.3218 | 7.1389 | 22.5633 | 16.1765 | 4.6195 | 12.3031 | 0.0257 | 0.0062 |
| Tb927.5.1210 | 53.1483 | 123.7415 | 32.5915 | 63.9708 | 76.9908 | 66.2778 | 0.0254 | 0.0126 |
| Tb927.10.12750 | 1807.0433 | 1149.3685 | 1105.6040 | 1406.2548 | 1253.1029 | 1321.5871 | 0.0253 | 0.0315 |
| Tb927.4.5110 | 73.0790 | 40.4540 | 2.5070 | 41.1766 | 22.7893 | 48.8154 | 0.0252 | 0.0073 |
| Tb927.5.4640 | 43.1830 | 9.5186 | 27.5774 | 23.8971 | 22.7893 | 30.5592 | 0.0244 | 0.0094 |
| Tb927.8.1060 | 205.9498 | 276.0388 | 313.3798 | 251.8391 | 290.4094 | 244.8707 | 0.0234 | 0.0263 |
| Tb927.3.1490 | 56.4701 | 97.5654 | 7.5211 | 51.4708 | 54.5095 | 53.1810 | 0.0232 | 0.0084 |
| Tb927.5.1220 | 9011.9641 | 9694.6731 | 9266.0141 | 9355.9143 | 8896.7534 | 9287.6223 | 0.0230 | 0.0906 |
| Tb927.7.2280 | 465.0479 | 373.6042 | 381.0698 | 376.4719 | 415.4426 | 402.4292 | 0.0230 | 0.0349 |
| Tb927.11.11150 | 112.9402 | 204.6495 | 92.7604 | 150.7358 | 134.2720 | 121.0463 | 0.0229 | 0.0160 |
| Tb927.3.1780 | 13.2871 | 57.1115 | 30.0845 | 25.3677 | 44.3467 | 30.9561 | 0.0227 | 0.0093 |
| Tb927.8.6410 | 189.3409 | 76.1486 | 22.5633 | 83.4562 | 109.0190 | 88.1058 | 0.0227 | 0.0093 |
| Tb927.9.12550 | 19.9306 | 4.7593 | 20.0563 | 21.6913 | 5.2354 | 16.6687 | 0.0226 | 0.0060 |
| Tb927.5.2100 | 99.6531 | 104.7044 | 102.7886 | 92.6474 | 106.5553 | 103.5839 | 0.0221 | 0.0200 |
| Tb927.11.16390 | 288.9941 | 368.8450 | 453.7740 | 351.1041 | 386.8020 | 362.3451 | 0.0220 | 0.0270 |
| Tb927.8.4380 | 192.6627 | 328.3910 | 401.1262 | 316.1775 | 303.0359 | 294.8767 | 0.0219 | 0.0200 |

| | | | | | | | | |
|---|---|---|---|---|---|---|---|---|
| Tb927.7.7510 | 584.6317 | 444.9936 | 366.0276 | 479.4134 | 493.3573 | 396.4761 | 0.0206 | 0.0240 |
| Tb927.2.6280 | 6.6435 | 16.6575 | 7.5211 | 8.4559 | 14.4743 | 7.9375 | 0.0200 | 0.0054 |
| Tb927.11.10420 | 56.4701 | 38.0743 | 25.0704 | 43.3825 | 25.2530 | 48.0216 | 0.0199 | 0.0094 |
| Tb927.7.1430 | 212.5933 | 392.6414 | 406.1402 | 301.4716 | 273.4715 | 428.2260 | 0.0193 | 0.0157 |
| Tb927.6.4190 | 195.9845 | 185.6123 | 115.3238 | 141.5446 | 176.1550 | 170.6554 | 0.0186 | 0.0162 |
| Tb927.11.6270 | 651.0671 | 587.7723 | 654.3370 | 516.5459 | 689.8379 | 660.7936 | 0.0185 | 0.0269 |
| Tb927.11.10480 | 1112.7932 | 1073.2198 | 764.6467 | 1030.8859 | 963.3094 | 917.1735 | 0.0170 | 0.0253 |
| Tb927.8.580 | 255.7763 | 302.2149 | 230.6475 | 268.3833 | 225.1212 | 287.7329 | 0.0166 | 0.0191 |
| Tb927.10.12180 | 86.3660 | 57.1115 | 37.6056 | 66.9120 | 36.6476 | 73.8184 | 0.0161 | 0.0084 |
| Tb927.8.5380 | 176.0539 | 185.6123 | 110.3097 | 165.8094 | 186.9338 | 113.1088 | 0.0152 | 0.0118 |
| Tb927.9.12500 | 375.3601 | 268.8999 | 243.1827 | 287.8686 | 286.0980 | 298.0516 | 0.0145 | 0.0170 |
| Tb927.4.2440 | 162.7668 | 107.0840 | 167.9716 | 121.6916 | 150.2861 | 159.5430 | 0.0143 | 0.0126 |
| Tb927.7.2570 | 152.8015 | 209.4087 | 200.5631 | 176.4712 | 180.4665 | 204.3896 | 0.0142 | 0.0155 |
| Tb927.9.10170 | 102.9749 | 126.1212 | 145.4082 | 143.0152 | 110.5588 | 119.8557 | 0.0132 | 0.0122 |
| Tb927.6.1280 | 910.1652 | 851.9129 | 739.5763 | 850.0029 | 772.3721 | 853.2770 | 0.0123 | 0.0232 |
| Tb927.7.7020 | 9.9653 | 4.7593 | 2.5070 | 7.7206 | 3.6956 | 5.1593 | 0.0115 | 0.0022 |
| Tb927.11.8330 | 318.8900 | 152.2973 | 280.7883 | 254.0450 | 237.1318 | 250.4269 | 0.0114 | 0.0100 |
| Tb927.9.12000 | 66.4354 | 133.2601 | 102.7886 | 93.3827 | 94.8527 | 115.4900 | 0.0112 | 0.0084 |
| Tb927.10.7205 | 102.9749 | 54.7318 | 72.7041 | 83.8238 | 70.2156 | 71.8340 | 0.0098 | 0.0069 |
| Tb927.5.550 | 724.1460 | 935.2004 | 817.2945 | 809.1939 | 829.9612 | 829.4646 | 0.0097 | 0.0180 |
| Tb927.10.4710 | 375.3601 | 302.2149 | 393.6050 | 358.4571 | 422.8337 | 280.5892 | 0.0096 | 0.0108 |
| Tb927.10.10950 | 26.5742 | 30.9354 | 20.0563 | 30.1472 | 25.8689 | 21.0343 | 0.0094 | 0.0040 |
| Tb927.10.5420 | 83.0443 | 21.4168 | 22.5633 | 36.0295 | 53.5856 | 33.7342 | 0.0091 | 0.0033 |
| Tb927.8.6970 | 288.9941 | 323.6317 | 218.1123 | 233.4567 | 316.2784 | 275.4299 | 0.0087 | 0.0094 |
| Tb927.10.7700 | 491.6221 | 473.5493 | 496.3936 | 517.6488 | 453.6300 | 481.4070 | 0.0084 | 0.0151 |
| Tb927.11.3900 | 93.0096 | 64.2504 | 5.0141 | 20.5883 | 88.0775 | 51.5935 | 0.0078 | 0.0021 |
| Tb927.6.1940 | 441.7955 | 571.1148 | 777.1819 | 577.9431 | 604.5321 | 606.8188 | 0.0057 | 0.0069 |
| Tb927.6.2000 | 169.4103 | 235.5848 | 193.0420 | 189.3389 | 200.1762 | 210.3427 | 0.0047 | 0.0053 |
| Tb927.10.8010 | 49.8266 | 45.2133 | 90.2534 | 92.6474 | 49.8901 | 42.8623 | 0.0041 | 0.0020 |
| Tb927.10.10890 | 23.2524 | 23.7964 | 27.5774 | 25.3677 | 26.1769 | 23.0186 | 0.0041 | 0.0020 |
| Tb927.4.4670 | 66.4354 | 83.2876 | 50.1408 | 43.3825 | 60.6688 | 95.6464 | 0.0039 | 0.0020 |
| Tb927.7.3740 | 308.9247 | 352.1874 | 338.4502 | 308.0893 | 365.5525 | 325.8327 | 0.0035 | 0.0048 |
| Tb927.2.3800 | 102.9749 | 28.5557 | 42.6197 | 47.4266 | 51.4299 | 71.8340 | 0.0029 | 0.0013 |
| Tb927.11.4850 | 435.1520 | 449.7529 | 468.8162 | 441.1780 | 495.5130 | 415.5260 | 0.0025 | 0.0039 |
| Tb927.7.6930 | 159.4450 | 242.7238 | 333.4361 | 205.8831 | 293.4891 | 238.9176 | 0.0025 | 0.0020 |
| Tb927.10.3690 | 26.5742 | 14.2779 | 77.7182 | 40.0737 | 37.2636 | 41.6717 | 0.0017 | 0.0006 |
| Tb927.1.2230 | 259.0981 | 97.5654 | 175.4927 | 184.1918 | 154.2896 | 188.9116 | 0.0004 | 0.0002 |
| Tb927.6.1660 | 255.7763 | 254.6220 | 165.4645 | 231.6184 | 156.7533 | 286.5423 | 0.0002 | 0.0002 |
| Tb927.11.6670 | 36.5395 | 76.1486 | 100.2815 | 76.1032 | 68.0599 | 71.8340 | -0.0001 | 0.0001 |
| Tb927.9.12700 | 93.0096 | 116.6026 | 25.0704 | 83.0885 | 65.5962 | 85.7246 | -0.0005 | 0.0002 |
| Tb927.10.3100 | 159.4450 | 114.2230 | 70.1971 | 104.4121 | 135.8118 | 100.4089 | -0.0006 | 0.0003 |
| Tb927.9.3130 | 166.0885 | 176.0937 | 132.8730 | 160.6623 | 155.8295 | 158.3523 | -0.0008 | 0.0008 |
| Tb927.10.720 | 215.9151 | 171.3344 | 80.2252 | 148.8976 | 165.3763 | 150.4149 | -0.0013 | 0.0008 |
| Tb927.10.6540 | 342.1424 | 330.7706 | 213.0983 | 305.5157 | 319.3580 | 259.5550 | -0.0022 | 0.0021 |
| Tb927.8.4440 | 561.3793 | 335.5299 | 581.6329 | 518.0165 | 475.8034 | 483.7882 | -0.0031 | 0.0033 |
| Tb927.10.3640 | 225.8804 | 287.9370 | 335.9432 | 290.0745 | 281.1705 | 286.1454 | -0.0039 | 0.0048 |
| Tb927.9.6130 | 192.6627 | 166.5751 | 233.1546 | 212.8684 | 175.2311 | 206.3740 | -0.0045 | 0.0047 |
| Tb927.10.1410 | 99.6531 | 78.5283 | 140.3942 | 139.3387 | 69.9077 | 110.7276 | -0.0047 | 0.0028 |
| Tb927.10.9270 | 16.6089 | 21.4168 | 22.5633 | 29.0442 | 12.0106 | 20.2405 | -0.0048 | 0.0019 |
| Tb927.5.3040 | 501.5874 | 409.2989 | 498.9007 | 516.5459 | 465.0247 | 431.7978 | -0.0072 | 0.0112 |
| Tb927.4.880 | 534.8051 | 592.5316 | 674.3933 | 609.5609 | 649.4947 | 557.2097 | -0.0081 | 0.0135 |
| Tb927.7.1070 | 249.1328 | 211.7884 | 213.0983 | 209.5595 | 218.0381 | 247.6488 | -0.0083 | 0.0103 |
| Tb927.11.15550 | 890.2346 | 1080.3588 | 849.8860 | 916.9149 | 997.8013 | 926.6985 | -0.0085 | 0.0155 |
| Tb927.10.5100 | 6.6435 | 52.3522 | 42.6197 | 39.7060 | 27.4087 | 37.3061 | -0.0091 | 0.0033 |
| Tb927.10.13810 | 1059.6449 | 1111.2941 | 970.2239 | 1087.8714 | 1143.1600 | 930.2703 | -0.0096 | 0.0175 |
| Tb927.3.1360 | 305.6029 | 118.9822 | 280.7883 | 276.8392 | 198.3284 | 231.7738 | -0.0099 | 0.0070 |
| Tb927.5.2810 | 2657.4166 | 2565.2571 | 2481.9681 | 2469.1261 | 2676.5095 | 2609.8370 | -0.0106 | 0.0309 |
| Tb927.2.5500 | 13.2871 | 21.4168 | 30.0845 | 12.5000 | 27.4087 | 26.1936 | -0.0117 | 0.0040 |
| Tb927.3.2110 | 16.6089 | 4.7593 | 17.5493 | 12.1324 | 16.9380 | 9.5250 | -0.0117 | 0.0033 |
| Tb927.3.5370 | 790.5814 | 682.9581 | 747.0975 | 716.9142 | 755.1261 | 761.2024 | -0.0118 | 0.0243 |
| Tb927.8.4110 | 205.9498 | 235.5848 | 218.1123 | 221.3243 | 230.9725 | 214.7083 | -0.0120 | 0.0156 |
| Tb927.11.11560 | 172.7321 | 268.8999 | 172.9857 | 230.8831 | 212.1868 | 180.1803 | -0.0130 | 0.0126 |
| Tb927.5.293b | 305.6029 | 292.6963 | 200.5631 | 255.1479 | 255.9175 | 292.4954 | -0.0131 | 0.0150 |
| Tb927.11.8220 | 162.7668 | 204.6495 | 245.6898 | 218.7507 | 198.6364 | 205.5802 | -0.0134 | 0.0151 |
| Tb927.10.10700 | 956.6700 | 904.2650 | 709.4919 | 906.9884 | 867.5328 | 815.9709 | -0.0143 | 0.0238 |
| Tb927.11.3480 | 169.4103 | 130.8805 | 162.9575 | 152.9417 | 181.3904 | 131.3650 | -0.0144 | 0.0138 |
| Tb927.11.7920 | 33.2177 | 59.4911 | 52.6478 | 47.4266 | 41.5751 | 59.9278 | -0.0155 | 0.0093 |
| Tb927.5.1700 | 325.5335 | 237.9645 | 203.0701 | 267.6480 | 239.5955 | 261.9362 | -0.0156 | 0.0170 |
| Tb927.5.3570 | 524.8398 | 697.2359 | 717.0130 | 639.3404 | 640.5638 | 689.3684 | -0.0157 | 0.0250 |
| Tb927.10.4090 | 39.8612 | 45.2133 | 87.7463 | 55.1472 | 60.3608 | 60.7216 | -0.0160 | 0.0094 |
| Tb927.5.1060 | 219.2369 | 147.5380 | 167.9716 | 161.7653 | 190.9373 | 183.7522 | -0.0169 | 0.0170 |
| Tb927.5.890 | 86.3660 | 107.0840 | 57.6619 | 91.9121 | 80.9944 | 81.3590 | -0.0170 | 0.0126 |
| Tb927.9.6510 | 455.0826 | 390.2618 | 398.6191 | 428.3103 | 396.9648 | 429.4166 | -0.0174 | 0.0282 |
| Tb927.8.7870 | 139.5144 | 154.6769 | 260.7320 | 179.7800 | 198.9443 | 185.7366 | -0.0176 | 0.0151 |

| | | | | | | | | |
|---|---|---|---|---|---|---|---|---|
| Tb927.11.10390 | 112.9402 | 66.6301 | 313.3798 | 163.6035 | 196.1727 | 140.0962 | -0.0176 | 0.0087 |
| Tb927.3.5060 | 940.0611 | 878.0889 | 992.7872 | 914.7090 | 938.9803 | 991.3888 | -0.0179 | 0.0389 |
| Tb927.10.2590 | 169.4103 | 176.0937 | 195.5490 | 170.9565 | 194.0169 | 184.1491 | -0.0186 | 0.0215 |
| Tb927.4.320 | 445.1173 | 611.5687 | 691.9426 | 614.7080 | 502.9042 | 661.9842 | -0.0197 | 0.0238 |
| Tb927.10.15090 | 69.7572 | 73.7690 | 82.7323 | 73.8973 | 71.7555 | 84.5340 | -0.0198 | 0.0155 |
| Tb927.9.1980 | 166.0885 | 138.0194 | 110.3097 | 143.7505 | 139.1994 | 134.1431 | -0.0200 | 0.0192 |
| Tb927.2.5070 | 79.7225 | 80.9079 | 90.2534 | 83.0885 | 65.2882 | 106.7588 | -0.0206 | 0.0150 |
| Tb927.6.3030 | 880.2693 | 768.6253 | 1088.0547 | 902.5766 | 1016.5870 | 857.2457 | -0.0207 | 0.0309 |
| Tb927.9.11660 | 166.0885 | 107.0840 | 52.6478 | 109.1915 | 105.6314 | 112.3151 | -0.0210 | 0.0128 |
| Tb927.11.16860 | 584.6317 | 616.3280 | 599.1822 | 581.2520 | 631.9408 | 615.9469 | -0.0217 | 0.0428 |
| Tb927.8.5570 | 3.3218 | 4.7593 | 2.5070 | 3.3088 | 4.3115 | 3.1750 | -0.0220 | 0.0039 |
| Tb927.11.1200 | 63.1136 | 52.3522 | 57.6619 | 61.3973 | 45.2706 | 68.6590 | -0.0222 | 0.0144 |
| Tb927.4.1770 | 26.5742 | 64.2504 | 25.0704 | 23.1618 | 52.0458 | 43.6560 | -0.0225 | 0.0094 |
| Tb927.4.1210 | 89.6878 | 123.7415 | 52.6478 | 98.8974 | 73.2953 | 98.8214 | -0.0236 | 0.0151 |
| Tb927.10.11110 | 199.3062 | 411.6786 | 426.1965 | 356.6189 | 356.3136 | 348.4545 | -0.0243 | 0.0213 |
| Tb927.7.4660 | 232.5240 | 259.3813 | 278.2813 | 266.9127 | 265.4644 | 254.3956 | -0.0256 | 0.0352 |
| Tb927.11.13990 | 86.3660 | 140.3990 | 102.7886 | 129.0446 | 108.4031 | 100.8057 | -0.0256 | 0.0204 |
| Tb927.11.9110 | 252.4546 | 204.6495 | 137.8871 | 198.1624 | 152.1339 | 252.8081 | -0.0258 | 0.0200 |
| Tb927.7.2780 | 614.5276 | 563.9758 | 556.5625 | 596.6932 | 638.7160 | 527.8411 | -0.0264 | 0.0445 |
| Tb927.7.4260 | 176.0539 | 78.5283 | 127.8590 | 108.8239 | 142.5870 | 134.1431 | -0.0270 | 0.0191 |
| Tb927.5.2430 | 298.9594 | 278.4184 | 396.1121 | 308.4569 | 348.3066 | 336.5483 | -0.0271 | 0.0338 |
| Tb927.11.2030 | 176.0539 | 147.5380 | 260.7320 | 162.5006 | 193.7090 | 240.1082 | -0.0273 | 0.0226 |
| Tb927.11.9480 | 172.7321 | 159.4362 | 255.7179 | 211.0301 | 204.4877 | 184.9428 | -0.0274 | 0.0267 |
| Tb927.1.3810 | 76.4007 | 30.9354 | 75.2112 | 93.7503 | 35.1078 | 56.3560 | -0.0294 | 0.0134 |
| Tb927.10.11670 | 169.4103 | 195.1309 | 263.2390 | 169.4859 | 237.1318 | 236.9332 | -0.0300 | 0.0273 |
| Tb927.10.1580 | 46.5048 | 57.1115 | 30.0845 | 51.1031 | 44.9626 | 40.4810 | -0.0303 | 0.0170 |
| Tb927.10.8090 | 1046.3578 | 1339.7400 | 1000.3083 | 1180.5187 | 1139.7724 | 1144.1849 | -0.0304 | 0.0539 |
| Tb927.11.2910 | 162.7668 | 152.2973 | 275.7742 | 205.5154 | 217.4221 | 182.1647 | -0.0305 | 0.0263 |
| Tb927.11.2230 | 494.9438 | 306.9742 | 338.4502 | 417.6485 | 331.6765 | 410.3667 | -0.0326 | 0.0349 |
| Tb927.1.3170 | 1906.6964 | 1925.1327 | 1569.4061 | 1773.9031 | 1927.2347 | 1819.6628 | -0.0327 | 0.0734 |
| Tb927.3.4680 | 245.8110 | 199.8902 | 190.5349 | 222.4272 | 233.7442 | 190.8959 | -0.0331 | 0.0372 |
| Tb927.3.3410 | 265.7417 | 264.1406 | 92.7604 | 194.1183 | 215.2664 | 225.8207 | -0.0331 | 0.0214 |
| Tb927.10.320 | 86.3660 | 35.6947 | 22.5633 | 46.6913 | 52.9697 | 45.2435 | -0.0333 | 0.0151 |
| Tb927.10.14090 | 29.8959 | 66.6301 | 80.2252 | 58.8237 | 52.6617 | 72.2309 | -0.0336 | 0.0184 |
| Tb927.11.7560 | 511.5527 | 414.0582 | 734.5623 | 520.9577 | 627.3214 | 552.0504 | -0.0340 | 0.0365 |
| Tb927.4.980 | 102.9749 | 180.8530 | 90.2534 | 133.4563 | 133.6561 | 118.6650 | -0.0356 | 0.0264 |
| Tb927.10.15110 | 63.1136 | 80.9079 | 80.2252 | 72.7944 | 74.2192 | 84.5340 | -0.0357 | 0.0274 |
| Tb927.6.2490 | 36.5395 | 195.1309 | 213.0983 | 125.3681 | 181.0825 | 152.7961 | -0.0358 | 0.0166 |
| Tb927.11.3120 | 322.2118 | 347.4281 | 391.0980 | 406.6190 | 335.0641 | 349.2483 | -0.0366 | 0.0506 |
| Tb927.9.6720 | 338.8206 | 276.0388 | 288.3094 | 314.3393 | 315.6624 | 292.4954 | -0.0381 | 0.0547 |
| Tb927.8.4530 | 126.2273 | 140.3990 | 253.2109 | 169.1182 | 182.9302 | 184.5460 | -0.0384 | 0.0307 |
| Tb927.3.4970 | 332.1771 | 292.6963 | 248.1968 | 268.0156 | 309.5032 | 315.9109 | -0.0395 | 0.0502 |
| Tb927.2.3000 | 461.7261 | 316.4928 | 483.8584 | 433.8250 | 439.7717 | 419.4948 | -0.0395 | 0.0500 |
| Tb927.8.1700 | 647.7453 | 375.9839 | 386.0839 | 509.5606 | 431.4567 | 500.4569 | -0.0401 | 0.0412 |
| Tb927.11.10850 | 445.1173 | 402.1600 | 220.6194 | 356.9865 | 366.4764 | 372.6638 | -0.0426 | 0.0400 |
| Tb927.7.5460 | 428.5084 | 249.8627 | 418.6754 | 383.8248 | 313.8147 | 429.0197 | -0.0430 | 0.0415 |
| Tb927.10.9290 | 129.5491 | 140.3990 | 117.8308 | 131.6181 | 149.9782 | 117.8713 | -0.0432 | 0.0411 |
| Tb927.11.14690 | 594.5970 | 542.5590 | 564.0837 | 618.3845 | 574.9676 | 556.4160 | -0.0433 | 0.0877 |
| Tb927.9.7980 | 146.1579 | 52.3522 | 15.0422 | 42.6472 | 117.0261 | 57.9435 | -0.0438 | 0.0150 |
| Tb927.6.2480 | 325.5335 | 257.0016 | 436.2247 | 363.2365 | 328.5969 | 358.7732 | -0.0442 | 0.0483 |
| Tb927.10.6970 | 33.2177 | 64.2504 | 37.6056 | 40.8090 | 56.3573 | 43.6560 | -0.0448 | 0.0243 |
| Tb927.11.11550 | 136.1926 | 302.2149 | 155.4364 | 225.3684 | 213.7266 | 177.4022 | -0.0448 | 0.0331 |
| Tb927.5.1910 | 448.4391 | 383.1228 | 446.2528 | 488.9723 | 403.7400 | 423.0666 | -0.0449 | 0.0694 |
| Tb927.11.15870 | 169.4103 | 285.5574 | 258.2250 | 234.9273 | 227.5849 | 279.3986 | -0.0455 | 0.0454 |
| Tb927.11.14720 | 26.5742 | 2.3796 | 32.5915 | 25.3677 | 9.8548 | 27.7811 | -0.0455 | 0.0126 |
| Tb927.10.3540 | 568.0228 | 790.0421 | 967.7168 | 745.5908 | 859.2178 | 803.2710 | -0.0456 | 0.0567 |
| Tb927.10.1070 | 451.7608 | 409.2989 | 338.4502 | 382.3542 | 413.9028 | 438.1478 | -0.0464 | 0.0695 |
| Tb927.6.1170 | 142.8361 | 178.4734 | 195.5490 | 164.3388 | 215.5743 | 156.3680 | -0.0470 | 0.0445 |
| Tb927.7.6810 | 388.6472 | 237.9645 | 293.3235 | 302.9422 | 392.3453 | 250.0300 | -0.0473 | 0.0435 |
| Tb927.9.5000 | 558.0575 | 435.4750 | 646.8159 | 600.7373 | 537.0881 | 556.0191 | -0.0478 | 0.0687 |
| Tb927.11.11660 | 1302.1341 | 1270.7303 | 1078.0265 | 1186.0335 | 1228.7738 | 1358.8932 | -0.0493 | 0.1068 |
| Tb927.11.7590 | 102.9749 | 45.2133 | 55.1548 | 60.2943 | 64.6723 | 82.1527 | -0.0497 | 0.0287 |
| Tb927.10.16040 | 448.4391 | 342.6689 | 421.1825 | 392.6484 | 385.2622 | 473.4695 | -0.0502 | 0.0702 |
| Tb927.8.7940 | 189.3409 | 190.3716 | 172.9857 | 192.6477 | 189.0895 | 190.1022 | -0.0504 | 0.0640 |
| Tb927.11.11350 | 6.6435 | 16.6575 | 72.7041 | 36.0295 | 32.6441 | 32.1467 | -0.0522 | 0.0162 |
| Tb927.7.2700 | 73.0790 | 111.8433 | 117.8308 | 134.9269 | 76.3749 | 105.1713 | -0.0522 | 0.0351 |
| Tb927.3.1850 | 102.9749 | 142.7787 | 177.9997 | 161.3976 | 155.8295 | 125.4119 | -0.0523 | 0.0445 |
| Tb927.3.5340 | 395.2907 | 397.4007 | 363.5206 | 385.6631 | 392.3453 | 420.2885 | -0.0524 | 0.0935 |
| Tb927.9.7020 | 352.1077 | 378.3635 | 376.0558 | 341.9129 | 403.7400 | 404.0167 | -0.0530 | 0.0854 |
| Tb927.11.15750 | 7846.0226 | 7384.0379 | 7067.3414 | 7460.3196 | 7602.9993 | 8062.4753 | -0.0533 | 0.2118 |
| Tb927.7.2110 | 93.0096 | 247.4831 | 115.3238 | 140.0740 | 170.3037 | 166.6867 | -0.0544 | 0.0348 |
| Tb927.6.1410 | 86.3660 | 202.2698 | 102.7886 | 121.6916 | 156.4454 | 131.7618 | -0.0546 | 0.0362 |
| Tb927.1.4690 | 136.1926 | 278.4184 | 198.0560 | 224.6331 | 194.9408 | 222.2489 | -0.0547 | 0.0472 |
| Tb927.3.3620 | 16.6089 | 42.8336 | 32.5915 | 34.9266 | 26.4848 | 36.1154 | -0.0553 | 0.0255 |

| | | | | | | | | |
|---|---|---|---|---|---|---|---|---|
| Tb927.3.620 | 451.7608 | 368.8450 | 428.7036 | 427.2073 | 427.7611 | 439.3384 | -0.0562 | 0.1005 |
| Tb927.7.5970 | 19.9306 | 4.7593 | 22.5633 | 17.2795 | 12.6265 | 18.6530 | -0.0574 | 0.0181 |
| Tb927.8.810 | 162.7668 | 223.6866 | 361.0135 | 225.3684 | 264.8485 | 291.7017 | -0.0575 | 0.0459 |
| Tb927.10.15760 | 53.1483 | 30.9354 | 70.1971 | 63.9708 | 51.7378 | 44.4498 | -0.0589 | 0.0320 |
| Tb927.7.6855 | 169.4103 | 59.4911 | 60.1689 | 91.5444 | 95.1607 | 109.9338 | -0.0589 | 0.0316 |
| Tb927.5.1710 | 76.4007 | 116.6026 | 50.1408 | 86.0297 | 107.4792 | 60.3247 | -0.0590 | 0.0336 |
| Tb927.10.1830 | 239.1675 | 211.7884 | 240.6757 | 251.1038 | 225.7371 | 242.4894 | -0.0591 | 0.0834 |
| Tb927.9.12680 | 186.0192 | 88.0469 | 90.2534 | 144.1181 | 110.2509 | 120.6494 | -0.0601 | 0.0406 |
| Tb927.10.1420 | 524.8398 | 430.7157 | 491.3795 | 469.8545 | 506.9077 | 527.4442 | -0.0607 | 0.1109 |
| Tb927.6.1290 | 69.7572 | 128.5008 | 67.6900 | 87.8679 | 93.9288 | 98.0276 | -0.0609 | 0.0422 |
| Tb927.10.10300 | 69.7572 | 38.0743 | 30.0845 | 45.5884 | 48.3502 | 47.2279 | -0.0615 | 0.0336 |
| Tb927.11.16410 | 162.7668 | 145.1583 | 135.3801 | 120.5886 | 188.1656 | 152.3992 | -0.0622 | 0.0547 |
| Tb927.10.9466 | 59.7919 | 123.7415 | 125.3519 | 147.7946 | 84.9979 | 93.2652 | -0.0640 | 0.0388 |
| Tb927.8.7900 | 215.9151 | 159.4362 | 203.0701 | 192.2801 | 192.4771 | 217.0895 | -0.0644 | 0.0764 |
| Tb927.11.440 | 568.0228 | 666.3006 | 676.9004 | 675.0023 | 736.9563 | 592.1345 | -0.0651 | 0.1163 |
| Tb927.10.10445 | 56.4701 | 157.0566 | 132.8730 | 133.8240 | 125.3411 | 107.5526 | -0.0653 | 0.0421 |
| Tb927.11.9610 | 102.9749 | 45.2133 | 77.7182 | 65.8090 | 91.7731 | 75.8027 | -0.0658 | 0.0406 |
| Tb927.7.3100 | 139.5144 | 76.1486 | 25.0704 | 82.7209 | 109.0190 | 57.5466 | -0.0662 | 0.0278 |
| Tb927.10.1060 | 19.9306 | 126.1212 | 20.0563 | 47.4266 | 75.1431 | 53.1810 | -0.0666 | 0.0225 |
| Tb927.1.4710 | 93.0096 | 57.1115 | 80.2252 | 91.9121 | 63.7484 | 83.7402 | -0.0668 | 0.0455 |
| Tb927.6.1180 | 195.9845 | 235.5848 | 210.5912 | 244.4861 | 193.7090 | 237.7269 | -0.0683 | 0.0839 |
| Tb927.11.18230 | 3.3218 | 11.8982 | 2.5070 | 10.6618 | 5.5433 | 2.7781 | -0.0684 | 0.0141 |
| Tb927.7.4900 | 23.2524 | 11.8982 | 45.1267 | 34.5589 | 32.9521 | 16.6687 | -0.0685 | 0.0250 |
| Tb927.7.7450 | 86.3660 | 126.1212 | 205.5772 | 133.8240 | 157.9852 | 150.0180 | -0.0686 | 0.0497 |
| Tb927.10.11090 | 471.6914 | 383.1228 | 378.5628 | 366.1777 | 435.1522 | 487.7569 | -0.0690 | 0.0968 |
| Tb927.1.3850 | 1468.2227 | 1427.7869 | 1769.9691 | 1712.1382 | 1518.8753 | 1668.0573 | -0.0692 | 0.1635 |
| Tb927.6.3190 | 481.6568 | 328.3910 | 338.4502 | 342.2806 | 431.4567 | 425.0510 | -0.0703 | 0.0877 |
| Tb927.10.8920 | 368.7166 | 240.3441 | 308.3657 | 317.6481 | 323.6695 | 315.5140 | -0.0705 | 0.0936 |
| Tb927.3.2820 | 242.4893 | 76.1486 | 135.3801 | 156.6182 | 156.7533 | 158.3523 | -0.0707 | 0.0438 |
| Tb927.10.13820 | 445.1173 | 297.4556 | 318.3939 | 384.1925 | 400.3524 | 322.6578 | -0.0710 | 0.0886 |
| Tb927.4.770 | 2169.1163 | 2098.8468 | 2241.2924 | 2228.6841 | 2330.0508 | 2279.6386 | -0.0714 | 0.3030 |
| Tb927.3.2150 | 577.9881 | 547.3183 | 446.2528 | 588.2373 | 551.5624 | 507.9975 | -0.0721 | 0.1256 |
| Tb927.4.2620 | 209.2716 | 190.3716 | 100.2815 | 154.0446 | 202.9479 | 165.8929 | -0.0723 | 0.0561 |
| Tb927.11.360 | 338.8206 | 399.7803 | 350.9854 | 380.1484 | 343.3791 | 426.2416 | -0.0733 | 0.1139 |
| Tb927.4.4920 | 16.6089 | 61.8708 | 97.7745 | 55.8825 | 82.2262 | 49.6091 | -0.0734 | 0.0308 |
| Tb927.8.4470 | 156.1232 | 64.2504 | 52.6478 | 88.9709 | 117.9500 | 76.1996 | -0.0736 | 0.0384 |
| Tb927.8.7110 | 873.6257 | 1020.8676 | 912.5620 | 1061.4007 | 972.2403 | 926.3016 | -0.0737 | 0.1766 |
| Tb927.7.4700 | 405.2560 | 330.7706 | 386.0839 | 359.9277 | 370.1720 | 448.0696 | -0.0739 | 0.1105 |
| Tb927.11.13870 | 102.9749 | 69.0097 | 117.8308 | 91.1768 | 90.2333 | 123.0306 | -0.0751 | 0.0552 |
| Tb927.11.3920 | 202.6280 | 240.3441 | 193.0420 | 217.6478 | 209.7230 | 244.8707 | -0.0759 | 0.0979 |
| Tb927.11.4990 | 122.9055 | 73.7690 | 95.2675 | 122.0592 | 97.6244 | 85.3277 | -0.0770 | 0.0576 |
| Tb927.5.2790 | 242.4893 | 366.4653 | 243.1827 | 324.2658 | 258.9972 | 319.8797 | -0.0772 | 0.0869 |
| Tb927.8.1305 | 109.6184 | 199.8902 | 298.3376 | 231.2508 | 203.8717 | 210.7396 | -0.0773 | 0.0564 |
| Tb927.11.3550 | 574.6663 | 609.1891 | 646.8159 | 622.7962 | 682.4468 | 629.8375 | -0.0777 | 0.1816 |
| Tb927.10.550 | 49.8266 | 35.6947 | 65.1830 | 36.7648 | 71.1395 | 50.7997 | -0.0780 | 0.0404 |
| Tb927.4.1080 | 425.1867 | 328.3910 | 313.3798 | 399.6337 | 318.1261 | 403.6199 | -0.0784 | 0.1044 |
| Tb927.11.3940 | 604.5623 | 559.2165 | 526.4781 | 653.6787 | 544.1712 | 583.8002 | -0.0786 | 0.1543 |
| Tb927.6.3290 | 219.2369 | 78.5283 | 198.0560 | 109.1915 | 192.7851 | 219.0739 | -0.0788 | 0.0445 |
| Tb927.9.11040 | 76.4007 | 88.0469 | 87.7463 | 84.5591 | 80.6864 | 102.3932 | -0.0790 | 0.0656 |
| Tb927.5.1650 | 275.7070 | 383.1228 | 198.0560 | 283.8245 | 342.1473 | 280.5892 | -0.0793 | 0.0776 |
| Tb927.2.4210 | 903.5217 | 744.8288 | 591.6611 | 705.1495 | 819.4905 | 835.0208 | -0.0797 | 0.1211 |
| Tb927.10.2630 | 817.1556 | 656.7820 | 629.2666 | 722.4289 | 721.5581 | 771.9180 | -0.0813 | 0.1676 |
| Tb927.9.13630 | 96.3314 | 111.8433 | 105.2956 | 88.2356 | 89.0014 | 155.5742 | -0.0817 | 0.0564 |
| Tb927.9.6290 | 16.6089 | 28.5557 | 7.5211 | 22.4265 | 18.1698 | 15.4780 | -0.0818 | 0.0278 |
| Tb927.5.2130 | 1308.7777 | 1641.9549 | 1667.1806 | 1587.8731 | 1578.3122 | 1733.1445 | -0.0818 | 0.1986 |
| Tb927.7.340 | 328.8553 | 435.4750 | 461.2951 | 433.0897 | 405.2798 | 466.3258 | -0.0822 | 0.1272 |
| Tb927.6.2050 | 156.1232 | 159.4362 | 155.4364 | 159.1917 | 179.8506 | 159.5430 | -0.0823 | 0.1003 |
| Tb927.10.15170 | 122.9055 | 176.0937 | 125.3519 | 143.7505 | 143.2030 | 165.4960 | -0.0835 | 0.0857 |
| Tb927.11.5600 | 195.9845 | 326.0113 | 223.1264 | 243.3832 | 252.5300 | 298.8454 | -0.0841 | 0.0906 |
| Tb927.8.1810 | 255.7763 | 276.0388 | 318.3939 | 342.2806 | 248.8344 | 312.7359 | -0.0841 | 0.1061 |
| Tb927.8.7580 | 46.5048 | 78.5283 | 80.2252 | 97.7945 | 42.8069 | 78.9777 | -0.0843 | 0.0445 |
| Tb927.9.12730 | 162.7668 | 152.2973 | 30.0845 | 147.0593 | 121.9535 | 95.6464 | -0.0853 | 0.0384 |
| Tb927.6.710 | 707.5372 | 449.7529 | 436.2247 | 502.9429 | 678.7512 | 502.0444 | -0.0862 | 0.0959 |
| Tb927.7.4160 | 16.6089 | 38.0743 | 22.5633 | 23.8971 | 35.1078 | 24.2093 | -0.0864 | 0.0365 |
| Tb927.10.1240 | 202.6280 | 199.8902 | 152.9293 | 186.7653 | 185.7019 | 215.8989 | -0.0865 | 0.1037 |
| Tb927.9.13020 | 116.2620 | 295.0760 | 172.9857 | 173.1624 | 230.0486 | 221.8520 | -0.0866 | 0.0627 |
| Tb927.8.5630 | 46.5048 | 92.8061 | 55.1548 | 55.5149 | 106.2474 | 46.0373 | -0.0866 | 0.0422 |
| Tb927.11.13060 | 79.7225 | 21.4168 | 32.5915 | 56.9855 | 44.6547 | 37.3061 | -0.0867 | 0.0372 |
| Tb927.11.9570 | 345.4642 | 264.1406 | 376.0558 | 338.6041 | 358.4693 | 347.2639 | -0.0871 | 0.1301 |
| Tb927.5.3590 | 83.0443 | 214.1680 | 85.2393 | 156.6182 | 109.9429 | 142.8743 | -0.0874 | 0.0510 |
| Tb927.1.1960 | 19.9306 | 47.5929 | 72.7041 | 44.1178 | 48.9662 | 58.3403 | -0.0877 | 0.0422 |
| Tb927.8.7890 | 186.0192 | 178.4734 | 208.0842 | 190.0742 | 198.0204 | 221.0583 | -0.0882 | 0.1163 |
| Tb927.11.14830 | 83.0443 | 97.5654 | 220.6194 | 131.2504 | 152.1339 | 145.6524 | -0.0884 | 0.0559 |
| Tb927.7.6280 | 89.6878 | 130.8805 | 47.6337 | 73.1620 | 91.1572 | 121.8400 | -0.0908 | 0.0510 |

| | | | | | | | | |
|---|---|---|---|---|---|---|---|---|
| Tb927.5.2600 | 156.1232 | 249.8627 | 303.3517 | 272.0598 | 248.5264 | 240.9019 | -0.0915 | 0.0934 |
| Tb927.10.11230 | 780.6161 | 975.6544 | 739.5763 | 866.1794 | 818.2586 | 980.2763 | -0.0919 | 0.1744 |
| Tb927.10.3700 | 418.5431 | 464.0307 | 403.6332 | 424.2662 | 419.4461 | 529.0317 | -0.0920 | 0.1505 |
| Tb927.11.5140 | 670.9977 | 682.9581 | 689.4356 | 748.1643 | 728.9493 | 702.4652 | -0.0924 | 0.2681 |
| Tb927.6.3730 | 205.9498 | 202.2698 | 200.5631 | 188.6036 | 216.1903 | 244.4738 | -0.0933 | 0.1194 |
| Tb927.5.1145 | 66.4354 | 195.1309 | 220.6194 | 171.3241 | 175.2311 | 172.6398 | -0.0937 | 0.0593 |
| Tb927.9.9090 | 335.4988 | 487.8272 | 423.6895 | 448.5309 | 479.8069 | 409.1761 | -0.0937 | 0.1440 |
| Tb927.7.6730 | 192.6627 | 257.0016 | 293.3235 | 275.3686 | 285.4820 | 236.9332 | -0.0940 | 0.1166 |
| Tb927.11.490 | 116.2620 | 95.1858 | 87.7463 | 81.6179 | 130.2685 | 105.5682 | -0.0943 | 0.0744 |
| Tb927.11.9600 | 26.5742 | 47.5929 | 72.7041 | 59.1914 | 52.6617 | 47.2279 | -0.0949 | 0.0510 |
| Tb927.9.13130 | 132.8708 | 159.4362 | 105.2956 | 148.8976 | 125.6490 | 150.8117 | -0.0950 | 0.0936 |
| Tb927.11.16615 | 817.1556 | 828.1164 | 905.0409 | 942.6503 | 915.8830 | 868.3582 | -0.0952 | 0.2830 |
| Tb927.11.15620 | 59.7919 | 28.5557 | 35.0985 | 55.1472 | 29.5645 | 45.2435 | -0.0953 | 0.0454 |
| Tb927.5.2560 | 43.1830 | 178.4734 | 70.1971 | 86.0297 | 117.6420 | 111.5213 | -0.0965 | 0.0468 |
| Tb927.10.5520 | 764.0073 | 326.0113 | 481.3514 | 591.5461 | 563.2650 | 518.7130 | -0.0977 | 0.0923 |
| Tb927.11.2410 | 2604.2683 | 3262.4931 | 3387.0089 | 3269.8641 | 3496.0000 | 3151.1717 | -0.0980 | 0.2638 |
| Tb927.1.3830 | 634.4582 | 721.0324 | 551.5485 | 673.8994 | 723.4059 | 644.9187 | -0.0982 | 0.2038 |
| Tb927.11.6760 | 950.0264 | 771.0049 | 619.2385 | 853.6794 | 813.6392 | 829.0677 | -0.0983 | 0.1711 |
| Tb927.2.1800 | 33.2177 | 7.1389 | 27.5774 | 17.2795 | 20.9415 | 33.3373 | -0.0986 | 0.0338 |
| Tb927.10.790 | 295.6376 | 111.8433 | 213.0983 | 218.3831 | 245.7548 | 195.6584 | -0.0998 | 0.0756 |
| Tb927.9.8410 | 53.1483 | 40.4540 | 22.5633 | 48.5296 | 41.8830 | 32.5436 | -0.1007 | 0.0500 |
| Tb927.2.5890 | 152.8015 | 442.6139 | 150.4223 | 254.0450 | 236.5159 | 313.1328 | -0.1012 | 0.0610 |
| Tb927.8.5820 | 139.5144 | 197.5105 | 200.5631 | 213.9713 | 190.9373 | 176.2116 | -0.1015 | 0.1167 |
| Tb927.2.2180 | 312.2465 | 311.7335 | 506.4218 | 455.1486 | 399.7364 | 360.7576 | -0.1015 | 0.1165 |
| Tb927.10.9150 | 136.1926 | 230.8255 | 170.4786 | 139.7064 | 223.5814 | 216.6927 | -0.1016 | 0.0869 |
| Tb927.10.5820 | 192.6627 | 83.2876 | 162.9575 | 145.2211 | 151.5180 | 170.2585 | -0.1016 | 0.0806 |
| Tb927.11.10840 | 717.5025 | 706.7545 | 551.5485 | 739.3408 | 732.0289 | 645.7124 | -0.1023 | 0.2038 |
| Tb927.11.890 | 215.9151 | 195.1309 | 135.3801 | 181.9859 | 246.0627 | 155.9711 | -0.1025 | 0.0925 |
| Tb927.7.4515 | 395.2907 | 306.9742 | 508.9288 | 441.1780 | 407.4355 | 452.0384 | -0.1032 | 0.1385 |
| Tb927.11.9860 | 232.5240 | 261.7609 | 122.8449 | 238.6038 | 207.2593 | 216.2958 | -0.1039 | 0.0927 |
| Tb927.11.14470 | 820.4774 | 844.7739 | 744.5904 | 838.6058 | 930.3573 | 819.9397 | -0.1043 | 0.2798 |
| Tb927.7.7250 | 39.8612 | 28.5557 | 20.0563 | 32.7207 | 46.1945 | 15.0812 | -0.1044 | 0.0396 |
| Tb927.5.670 | 79.7225 | 142.7787 | 17.5493 | 86.0297 | 91.4651 | 81.3590 | -0.1065 | 0.0429 |
| Tb927.1.1330 | 89.6878 | 104.7044 | 127.8590 | 135.6622 | 125.3411 | 87.7089 | -0.1078 | 0.0892 |
| Tb927.9.8040 | 494.9438 | 590.1519 | 549.0414 | 619.1198 | 654.7301 | 490.5350 | -0.1079 | 0.1864 |
| Tb927.10.11120 | 96.3314 | 64.2504 | 82.7323 | 60.2943 | 92.3890 | 107.9495 | -0.1082 | 0.0734 |
| Tb927.10.16160 | 93.0096 | 152.2973 | 112.8167 | 124.6328 | 125.3411 | 139.6993 | -0.1083 | 0.1042 |
| Tb927.1.4830 | 2228.9082 | 2758.0084 | 2544.6440 | 2753.3182 | 2565.0268 | 2817.7984 | -0.1090 | 0.3577 |
| Tb927.6.1710 | 504.9092 | 290.3167 | 275.7742 | 385.2954 | 401.5842 | 359.9638 | -0.1091 | 0.1174 |
| Tb927.7.300 | 451.7608 | 497.3458 | 295.8305 | 440.4427 | 465.3326 | 436.1634 | -0.1099 | 0.1467 |
| Tb927.7.1650 | 202.6280 | 99.9451 | 135.3801 | 200.3683 | 131.8083 | 136.9212 | -0.1120 | 0.0866 |
| Tb927.5.3620 | 242.4893 | 252.2424 | 461.2951 | 300.0010 | 401.5842 | 334.5640 | -0.1123 | 0.1055 |
| Tb927.10.4960 | 79.7225 | 59.4911 | 35.0985 | 75.0003 | 63.7484 | 47.6248 | -0.1130 | 0.0651 |
| Tb927.11.600 | 19.9306 | 59.4911 | 77.7182 | 32.3531 | 90.2333 | 49.2123 | -0.1135 | 0.0454 |
| Tb927.3.760 | 59.7919 | 28.5557 | 137.8871 | 91.5444 | 69.5997 | 84.1371 | -0.1139 | 0.0514 |
| Tb927.9.10050 | 79.7225 | 109.4637 | 85.2393 | 89.3385 | 129.3446 | 79.3746 | -0.1139 | 0.0865 |
| Tb927.11.14110 | 262.4199 | 356.9467 | 203.0701 | 331.2511 | 270.3918 | 291.3048 | -0.1156 | 0.1303 |
| Tb927.10.2650 | 132.8708 | 57.1115 | 90.2534 | 114.7063 | 87.4616 | 97.6308 | -0.1158 | 0.0825 |
| Tb927.2.4060 | 352.1077 | 192.7512 | 110.3097 | 232.3537 | 254.9937 | 217.4864 | -0.1164 | 0.0806 |
| Tb927.4.4610 | 142.8361 | 197.5105 | 248.1968 | 211.7654 | 229.7407 | 201.2146 | -0.1166 | 0.1311 |
| Tb927.7.1370 | 481.6568 | 330.7706 | 325.9150 | 427.5750 | 412.9789 | 385.3637 | -0.1169 | 0.1752 |
| Tb927.11.13120 | 484.9785 | 561.5962 | 353.4924 | 485.2958 | 538.6279 | 494.1069 | -0.1170 | 0.1766 |
| Tb927.4.3490 | 43.1830 | 23.7964 | 20.0563 | 26.1030 | 33.5680 | 32.9405 | -0.1190 | 0.0552 |
| Tb927.8.7810 | 83.0443 | 2.3796 | 22.5633 | 35.6619 | 46.8104 | 32.5436 | -0.1191 | 0.0326 |
| Tb927.10.15690 | 783.9379 | 744.8288 | 834.8438 | 831.2528 | 835.1966 | 900.9017 | -0.1193 | 0.3686 |
| Tb927.6.3570 | 611.2058 | 647.2634 | 784.7030 | 756.6202 | 758.2058 | 709.6090 | -0.1193 | 0.2866 |
| Tb927.10.7410 | 288.9941 | 257.0016 | 175.4927 | 223.8978 | 238.0557 | 319.0859 | -0.1196 | 0.1233 |
| Tb927.8.4290 | 36.5395 | 88.0469 | 137.8871 | 95.9562 | 102.5518 | 90.0902 | -0.1203 | 0.0693 |
| Tb927.7.3290 | 405.2560 | 361.7060 | 371.0417 | 384.9278 | 451.4743 | 397.2699 | -0.1206 | 0.2410 |
| Tb927.9.3620 | 508.2309 | 337.9096 | 408.6473 | 430.5162 | 418.8302 | 507.9975 | -0.1207 | 0.1823 |
| Tb927.2.3750 | 89.6878 | 95.1858 | 82.7323 | 69.8532 | 89.6173 | 131.7618 | -0.1209 | 0.0873 |
| Tb927.10.4350 | 391.9690 | 663.9209 | 498.9007 | 631.6198 | 533.0846 | 534.5880 | -0.1217 | 0.1680 |
| Tb927.10.3140 | 617.8494 | 454.5122 | 456.2810 | 555.1490 | 552.4863 | 546.0973 | -0.1219 | 0.2392 |
| Tb927.10.10940 | 36.5395 | 21.4168 | 17.5493 | 26.4707 | 27.1008 | 26.9874 | -0.1223 | 0.0554 |
| Tb927.3.3340 | 149.4797 | 111.8433 | 65.1830 | 131.2504 | 103.4757 | 117.4744 | -0.1226 | 0.0931 |
| Tb927.4.660 | 677.6412 | 485.4475 | 754.6186 | 689.7082 | 694.7653 | 700.0840 | -0.1228 | 0.2117 |
| Tb927.5.580 | 166.0885 | 133.2601 | 112.8167 | 162.5006 | 130.5765 | 152.7961 | -0.1233 | 0.1305 |
| Tb927.10.2890 | 667.6759 | 642.5041 | 586.6470 | 706.2524 | 682.1388 | 673.8904 | -0.1233 | 0.3634 |
| Tb927.9.13520 | 282.3505 | 214.1680 | 328.4220 | 288.9716 | 295.6448 | 312.7359 | -0.1239 | 0.1763 |
| Tb927.11.9900 | 159.4450 | 247.4831 | 203.0701 | 238.9714 | 214.6505 | 216.6927 | -0.1246 | 0.1600 |
| Tb927.10.10120 | 73.0790 | 157.0566 | 90.2534 | 86.7650 | 108.7111 | 157.1617 | -0.1264 | 0.0828 |
| Tb927.11.485 | 169.4103 | 173.7141 | 325.9150 | 265.4421 | 257.1494 | 210.3427 | -0.1267 | 0.1151 |
| Tb927.10.5620 | 59.7919 | 35.6947 | 147.9153 | 90.0738 | 87.1536 | 89.2964 | -0.1267 | 0.0627 |
| Tb927.10.7520 | 86.3660 | 61.8708 | 70.1971 | 75.3679 | 62.5166 | 99.2183 | -0.1269 | 0.0924 |

| | | | | | | | | |
|---|---|---|---|---|---|---|---|---|
| Tb927.4.2660 | 212.5933 | 71.3893 | 170.4786 | 186.7653 | 147.5144 | 158.3523 | -0.1277 | 0.0877 |
| Tb927.11.1320 | 29.8959 | 49.9725 | 72.7041 | 68.0149 | 54.8175 | 46.0373 | -0.1284 | 0.0734 |
| Tb927.10.1470 | 3.3218 | 16.6575 | 5.0141 | 8.0883 | 10.1628 | 9.9218 | -0.1302 | 0.0331 |
| Tb927.11.3830 | 1567.8758 | 1499.1763 | 1361.3219 | 1662.1380 | 1682.7118 | 1495.4175 | -0.1302 | 0.4600 |
| Tb927.11.15590 | 6.6435 | 104.7044 | 12.5352 | 45.2207 | 55.1254 | 36.9092 | -0.1303 | 0.0360 |
| Tb927.10.10880 | 106.2967 | 149.9176 | 185.5208 | 191.9124 | 154.9056 | 140.4930 | -0.1309 | 0.1238 |
| Tb927.1.1000 | 33.2177 | 11.8982 | 30.0845 | 33.4560 | 20.0176 | 27.7811 | -0.1312 | 0.0529 |
| Tb927.1.1500 | 232.5240 | 378.3635 | 340.9572 | 361.0306 | 374.4834 | 313.9266 | -0.1314 | 0.1782 |
| Tb927.9.10500 | 950.0264 | 751.9678 | 686.9285 | 862.8706 | 881.0832 | 862.8019 | -0.1319 | 0.3068 |
| Tb927.11.10180 | 259.0981 | 304.5945 | 172.9857 | 268.7509 | 254.6857 | 283.7642 | -0.1321 | 0.1581 |
| Tb927.6.570 | 617.8494 | 311.7335 | 320.9009 | 502.9429 | 454.8619 | 405.6042 | -0.1335 | 0.1332 |
| Tb927.11.7030 | 59.7919 | 52.3522 | 20.0563 | 31.2501 | 49.8901 | 62.7059 | -0.1335 | 0.0609 |
| Tb927.9.12670 | 79.7225 | 54.7318 | 125.3519 | 97.0592 | 93.3129 | 94.8527 | -0.1339 | 0.0972 |
| Tb927.4.3510 | 39.8612 | 33.3150 | 20.0563 | 23.8971 | 39.7273 | 37.7029 | -0.1348 | 0.0634 |
| Tb927.10.12370 | 551.4139 | 711.5138 | 531.4922 | 662.5023 | 659.9655 | 653.2530 | -0.1350 | 0.2989 |
| Tb927.11.12440 | 471.6914 | 568.7351 | 651.8300 | 606.9874 | 610.0754 | 650.0780 | -0.1358 | 0.2970 |
| Tb927.3.1990 | 2703.9214 | 3248.2152 | 3274.1922 | 3405.8940 | 3376.8182 | 3371.8331 | -0.1361 | 0.5536 |
| Tb927.4.4760 | 102.9749 | 19.0372 | 25.0704 | 55.8825 | 35.4158 | 67.4684 | -0.1380 | 0.0500 |
| Tb927.11.14250 | 159.4450 | 121.3619 | 235.6616 | 178.3094 | 199.2523 | 191.2928 | -0.1387 | 0.1371 |
| Tb927.11.10130 | 322.2118 | 459.2715 | 245.6898 | 360.2953 | 359.7012 | 413.5417 | -0.1391 | 0.1645 |
| Tb927.4.3530 | 146.1579 | 295.0760 | 135.3801 | 146.3240 | 224.8132 | 266.6987 | -0.1392 | 0.0977 |
| Tb927.1.1230 | 225.8804 | 295.0760 | 188.0279 | 249.2656 | 279.0148 | 254.3956 | -0.1395 | 0.1867 |
| Tb927.6.3740 | 83.0443 | 107.0840 | 60.1689 | 102.9415 | 72.0634 | 101.5995 | -0.1407 | 0.1053 |
| Tb927.11.11910 | 59.7919 | 109.4637 | 125.3519 | 96.3239 | 137.6596 | 94.0589 | -0.1412 | 0.1035 |
| Tb927.4.5390 | 39.8612 | 45.2133 | 55.1548 | 71.3238 | 39.7273 | 44.4498 | -0.1416 | 0.0820 |
| Tb927.11.11720 | 1574.5193 | 1108.9145 | 1795.0395 | 1609.5643 | 1627.8943 | 1700.2040 | -0.1419 | 0.2662 |
| Tb927.7.6350 | 83.0443 | 135.6398 | 157.9434 | 135.2946 | 150.9020 | 133.7462 | -0.1422 | 0.1366 |
| Tb927.10.10920 | 9.9653 | 38.0743 | 20.0563 | 27.5736 | 25.5610 | 23.8124 | -0.1425 | 0.0564 |
| Tb927.10.7890 | 26.5742 | 73.7690 | 57.6619 | 68.0149 | 53.8936 | 55.5622 | -0.1425 | 0.0846 |
| Tb927.10.13870 | 109.6184 | 35.6947 | 85.2393 | 58.0884 | 103.1677 | 90.4870 | -0.1426 | 0.0785 |
| Tb927.10.9060 | 1601.0935 | 1625.2974 | 1867.7436 | 1750.0060 | 1832.0740 | 2047.8648 | -0.1430 | 0.4787 |
| Tb927.11.9050 | 23.2524 | 35.6947 | 37.6056 | 36.3972 | 52.6617 | 18.2562 | -0.1431 | 0.0591 |
| Tb927.5.3500 | 302.2811 | 321.2521 | 195.5490 | 300.3687 | 310.4271 | 292.0985 | -0.1434 | 0.1937 |
| Tb927.1.4800 | 285.6723 | 280.7981 | 270.7602 | 294.8539 | 297.8006 | 331.7858 | -0.1438 | 0.2821 |
| Tb927.9.3080 | 6.6435 | 26.1761 | 72.7041 | 48.5296 | 22.4813 | 47.2279 | -0.1443 | 0.0456 |
| Tb927.3.5320 | 670.9977 | 625.8466 | 546.5344 | 759.9291 | 652.8823 | 620.7094 | -0.1447 | 0.3275 |
| Tb927.9.5350 | 79.7225 | 26.1761 | 12.5352 | 38.6031 | 49.2741 | 40.0842 | -0.1448 | 0.0544 |
| Tb927.7.5130 | 205.9498 | 71.3893 | 92.7604 | 138.6034 | 125.6490 | 139.6993 | -0.1454 | 0.0954 |
| Tb927.7.1110 | 425.1867 | 406.9193 | 343.4643 | 402.9426 | 478.2671 | 416.7167 | -0.1467 | 0.2923 |
| Tb927.10.9380 | 288.9941 | 302.2149 | 228.1405 | 295.5892 | 286.4059 | 324.6421 | -0.1475 | 0.2516 |
| Tb927.5.2990 | 863.6604 | 1032.7659 | 897.5198 | 975.0033 | 1015.9711 | 1112.0382 | -0.1482 | 0.4466 |
| Tb927.11.14550 | 83.0443 | 168.9548 | 177.9997 | 178.6771 | 143.5109 | 159.5430 | -0.1485 | 0.1294 |
| Tb927.6.4740 | 3.3218 | 2.3796 | 20.0563 | 11.7647 | 10.4708 | 6.7468 | -0.1487 | 0.0339 |
| Tb927.8.2850 | 205.9498 | 195.1309 | 350.9854 | 293.0157 | 270.0839 | 273.0486 | -0.1487 | 0.1656 |
| Tb927.3.1070 | 521.5180 | 671.0598 | 624.2526 | 644.8551 | 676.9035 | 701.2746 | -0.1488 | 0.3829 |
| Tb927.7.4580 | 139.5144 | 128.5008 | 77.7182 | 147.0593 | 125.3411 | 108.7432 | -0.1488 | 0.1305 |
| Tb927.8.6220 | 79.7225 | 64.2504 | 142.9012 | 112.8680 | 109.6350 | 96.4401 | -0.1490 | 0.1105 |
| Tb927.8.4760 | 242.4893 | 383.1228 | 386.0839 | 388.6043 | 381.8746 | 359.5670 | -0.1496 | 0.2243 |
| Tb927.4.700 | 79.7225 | 61.8708 | 135.3801 | 86.7650 | 111.1748 | 109.9338 | -0.1497 | 0.1089 |
| Tb927.1.2970 | 142.8361 | 145.1583 | 135.3801 | 158.4564 | 130.5765 | 180.9741 | -0.1499 | 0.1725 |
| Tb927.10.12170 | 528.1616 | 566.3555 | 676.9004 | 641.1787 | 665.5088 | 666.3498 | -0.1515 | 0.3957 |
| Tb927.9.4930 | 328.8553 | 573.4944 | 280.7883 | 450.0015 | 420.3700 | 448.0696 | -0.1517 | 0.1644 |
| Tb927.2.5190 | 269.0634 | 318.8724 | 238.1687 | 310.2952 | 276.5511 | 333.3733 | -0.1529 | 0.2513 |
| Tb927.6.4030 | 322.2118 | 352.1874 | 325.9150 | 388.6043 | 380.9507 | 344.4858 | -0.1534 | 0.3370 |
| Tb927.11.7100 | 252.4546 | 330.7706 | 230.6475 | 343.3835 | 295.6448 | 269.0799 | -0.1542 | 0.2200 |
| Tb927.5.3240 | 222.5586 | 223.6866 | 308.3657 | 286.0304 | 282.0944 | 274.6361 | -0.1551 | 0.2507 |
| Tb927.11.9390 | 146.1579 | 76.1486 | 105.2956 | 145.5887 | 123.8013 | 91.6777 | -0.1551 | 0.1207 |
| Tb927.5.2420 | 182.6974 | 235.5848 | 183.0138 | 265.4421 | 204.1797 | 202.4052 | -0.1553 | 0.1993 |
| Tb927.4.2590 | 136.1926 | 102.3247 | 77.7182 | 123.5298 | 113.9464 | 111.1244 | -0.1555 | 0.1494 |
| Tb927.10.12430 | 169.4103 | 45.2133 | 147.9153 | 156.9858 | 111.4827 | 132.5556 | -0.1559 | 0.0906 |
| Tb927.8.3570 | 43.1830 | 57.1115 | 122.8449 | 106.6180 | 61.2847 | 82.9465 | -0.1569 | 0.0877 |
| Tb927.11.7890 | 617.8494 | 673.4395 | 767.1538 | 825.3705 | 735.1085 | 740.5650 | -0.1571 | 0.4287 |
| Tb927.9.7800 | 69.7572 | 38.0743 | 162.9575 | 138.2358 | 71.1395 | 93.2652 | -0.1574 | 0.0747 |
| Tb927.3.4250 | 1013.1401 | 1480.1391 | 1712.3073 | 1668.3880 | 1541.0486 | 1491.4488 | -0.1574 | 0.2817 |
| Tb927.3.3660 | 305.6029 | 323.6317 | 330.9291 | 379.0454 | 346.7667 | 348.0576 | -0.1587 | 0.3581 |
| Tb927.6.1680 | 169.4103 | 145.1583 | 193.0420 | 204.4125 | 188.7815 | 173.0366 | -0.1593 | 0.2191 |
| Tb927.10.11850 | 149.4797 | 107.0840 | 120.3378 | 134.5593 | 125.0331 | 158.3523 | -0.1593 | 0.1760 |
| Tb927.10.9410 | 129.5491 | 285.5574 | 213.0983 | 222.7949 | 241.4433 | 243.6800 | -0.1596 | 0.1611 |
| Tb927.7.1600 | 491.6221 | 278.4184 | 203.0701 | 348.8982 | 410.5152 | 321.0703 | -0.1603 | 0.1444 |
| Tb927.6.3420 | 405.2560 | 809.0792 | 639.2948 | 641.1787 | 715.0909 | 725.4839 | -0.1614 | 0.2118 |
| Tb927.10.6310 | 53.1483 | 78.5283 | 37.6056 | 72.0591 | 50.8140 | 67.4684 | -0.1623 | 0.1035 |
| Tb927.5.3745 | 49.8266 | 59.4911 | 95.2675 | 73.8973 | 78.8386 | 78.1840 | -0.1623 | 0.1234 |
| Tb927.10.7050 | 222.5586 | 247.4831 | 233.1546 | 240.8096 | 285.4820 | 262.3331 | -0.1627 | 0.2892 |
| Tb927.2.380 | 132.8708 | 161.8158 | 52.6478 | 102.9415 | 133.3481 | 152.0024 | -0.1628 | 0.1037 |

| | | | | | | | | |
|---|---|---|---|---|---|---|---|---|
| Tb927.11.155 | 744.0767 | 713.8935 | 413.6613 | 644.1198 | 717.8626 | 729.4526 | -0.1631 | 0.2274 |
| Tb927.8.2395 | 205.9498 | 249.8627 | 165.4645 | 269.8539 | 201.4080 | 225.4239 | -0.1633 | 0.2034 |
| Tb927.11.390 | 19.9306 | 14.2779 | 2.5070 | 12.5000 | 21.8654 | 5.9531 | -0.1638 | 0.0411 |
| Tb927.6.4700 | 199.3062 | 128.5008 | 218.1123 | 168.3829 | 181.0825 | 260.7456 | -0.1643 | 0.1555 |
| Tb927.6.4470 | 242.4893 | 178.4734 | 160.4505 | 226.8390 | 202.0240 | 217.4864 | -0.1648 | 0.2271 |
| Tb927.11.8100 | 33.2177 | 35.6947 | 22.5633 | 29.0442 | 42.1910 | 30.9561 | -0.1650 | 0.0868 |
| Tb927.10.8230 | 315.5682 | 366.4653 | 371.0417 | 407.3543 | 395.1170 | 382.9825 | -0.1651 | 0.3921 |
| Tb927.6.3020 | 488.3003 | 694.8563 | 641.8018 | 703.6789 | 711.0874 | 641.3468 | -0.1654 | 0.3635 |
| Tb927.8.2170 | 46.5048 | 102.3247 | 47.6337 | 84.9268 | 64.9803 | 73.0246 | -0.1663 | 0.1055 |
| Tb927.10.2960 | 49.8266 | 85.6672 | 77.7182 | 94.1180 | 61.9006 | 86.1214 | -0.1670 | 0.1220 |
| Tb927.5.1140 | 584.6317 | 609.1891 | 654.3370 | 748.8996 | 576.8154 | 753.2650 | -0.1678 | 0.3663 |
| Tb927.2.900 | 23.2524 | 19.0372 | 25.0704 | 22.0589 | 22.1734 | 31.3530 | -0.1684 | 0.0781 |
| Tb927.9.2030 | 176.0539 | 133.2601 | 230.6475 | 224.6331 | 192.7851 | 189.3084 | -0.1690 | 0.1958 |
| Tb927.6.900 | 136.1926 | 221.3070 | 188.0279 | 207.7213 | 211.2629 | 200.0240 | -0.1692 | 0.2270 |
| Tb927.8.2910 | 96.3314 | 57.1115 | 82.7323 | 70.2208 | 73.2953 | 120.6494 | -0.1710 | 0.1171 |
| Tb927.4.2290 | 813.8338 | 740.0695 | 777.1819 | 940.4444 | 827.8055 | 853.2770 | -0.1716 | 0.5894 |
| Tb927.9.3760 | 468.3697 | 359.3264 | 280.7883 | 341.1776 | 507.2156 | 394.4918 | -0.1717 | 0.2138 |
| Tb927.8.6520 | 136.1926 | 178.4734 | 145.4082 | 192.6477 | 177.6949 | 150.4149 | -0.1723 | 0.2189 |
| Tb927.7.4770 | 195.9845 | 235.5848 | 198.0560 | 253.6773 | 224.1973 | 234.1551 | -0.1724 | 0.2941 |
| Tb927.11.3790 | 946.7047 | 480.6883 | 824.8156 | 851.1058 | 902.6406 | 777.0774 | -0.1725 | 0.2300 |
| Tb927.11.7160 | 43.1830 | 109.4637 | 15.0422 | 73.1620 | 60.0529 | 57.1497 | -0.1741 | 0.0706 |
| Tb927.8.4790 | 79.7225 | 107.0840 | 137.8871 | 127.5740 | 132.4242 | 109.5370 | -0.1747 | 0.1739 |
| Tb927.10.12390 | 139.5144 | 73.7690 | 160.4505 | 134.9269 | 121.0296 | 164.3054 | -0.1750 | 0.1437 |
| Tb927.11.6480 | 136.1926 | 47.5929 | 55.1548 | 100.0003 | 90.8492 | 74.6121 | -0.1765 | 0.1044 |
| Tb927.11.9430 | 126.2273 | 173.7141 | 32.5915 | 127.9416 | 130.5765 | 117.0775 | -0.1766 | 0.0923 |
| Tb927.10.10020 | 2282.0565 | 2374.8856 | 1820.1099 | 2434.5671 | 2526.2234 | 2364.9663 | -0.1784 | 0.6120 |
| Tb927.4.600 | 209.2716 | 306.9742 | 157.9434 | 256.9862 | 279.6307 | 228.2020 | -0.1785 | 0.1973 |
| Tb927.5.1340 | 89.6878 | 147.5380 | 30.0845 | 99.6327 | 91.7731 | 111.9182 | -0.1798 | 0.0935 |
| Tb927.6.3850 | 192.6627 | 207.0291 | 140.3942 | 208.8242 | 226.6610 | 175.4179 | -0.1804 | 0.2298 |
| Tb927.10.4190 | 83.0443 | 90.4265 | 65.1830 | 92.6474 | 88.6934 | 88.8996 | -0.1804 | 0.1771 |
| Tb927.11.9420 | 249.1328 | 142.7787 | 458.7880 | 352.5747 | 305.4996 | 306.3860 | -0.1805 | 0.1359 |
| Tb927.6.2940 | 2125.9333 | 1860.8823 | 1526.7864 | 2251.1106 | 2064.2784 | 1923.6435 | -0.1806 | 0.4962 |
| Tb927.10.10610 | 76.4007 | 42.8336 | 183.0138 | 138.9711 | 87.4616 | 117.0775 | -0.1813 | 0.0934 |
| Tb927.4.4790 | 617.8494 | 771.0049 | 792.2241 | 802.5763 | 860.1417 | 820.3365 | -0.1814 | 0.5409 |
| Tb927.11.13070 | 83.0443 | 178.4734 | 105.2956 | 164.3388 | 149.0543 | 105.9651 | -0.1814 | 0.1409 |
| Tb927.5.4030 | 142.8361 | 71.3893 | 195.5490 | 163.6035 | 160.4489 | 139.6993 | -0.1822 | 0.1401 |
| Tb927.11.5630 | 139.5144 | 240.3441 | 240.6757 | 197.4271 | 223.2734 | 288.9236 | -0.1827 | 0.1940 |
| Tb927.7.2420 | 99.6531 | 185.6123 | 100.2815 | 106.6180 | 188.1656 | 145.2555 | -0.1829 | 0.1390 |
| Tb927.9.10520 | 279.0287 | 207.0291 | 167.9716 | 262.8685 | 239.5955 | 234.1551 | -0.1832 | 0.2544 |
| Tb927.8.5650 | 548.0922 | 345.0485 | 358.5065 | 456.9869 | 493.9732 | 460.7696 | -0.1835 | 0.2994 |
| Tb927.9.4630 | 358.7512 | 306.9742 | 413.6613 | 439.3397 | 411.1311 | 374.6481 | -0.1838 | 0.3685 |
| Tb927.9.6660 | 192.6627 | 78.5283 | 175.4927 | 164.3388 | 147.8224 | 192.0865 | -0.1848 | 0.1486 |
| Tb927.10.6800 | 132.8708 | 64.2504 | 147.9153 | 124.2651 | 157.0613 | 108.7432 | -0.1851 | 0.1414 |
| Tb927.6.4260 | 159.4450 | 159.4362 | 213.0983 | 231.2508 | 181.6984 | 194.0709 | -0.1862 | 0.2517 |
| Tb927.10.11870 | 159.4450 | 147.5380 | 250.7038 | 187.1330 | 212.1868 | 237.7269 | -0.1880 | 0.2143 |
| Tb927.7.2680 | 129.5491 | 76.1486 | 122.8449 | 118.0151 | 148.7463 | 104.7745 | -0.1884 | 0.1713 |
| Tb927.10.12070 | 6.6435 | 52.3522 | 57.6619 | 43.7501 | 35.7237 | 55.9591 | -0.1884 | 0.0741 |
| Tb927.10.650 | 255.7763 | 278.4184 | 243.1827 | 309.1922 | 302.1121 | 275.4299 | -0.1888 | 0.3900 |
| Tb927.8.480 | 481.6568 | 456.8918 | 493.8866 | 500.7370 | 598.9887 | 531.8098 | -0.1890 | 0.5028 |
| Tb927.10.11130 | 176.0539 | 316.4928 | 132.8730 | 238.9714 | 237.1318 | 239.7113 | -0.1890 | 0.1727 |
| Tb927.5.530 | 368.7166 | 352.1874 | 293.3235 | 363.9718 | 408.6674 | 380.2043 | -0.1892 | 0.4203 |
| Tb927.5.4560 | 43.1830 | 21.4168 | 22.5633 | 37.8678 | 30.4884 | 28.9717 | -0.1893 | 0.0950 |
| Tb927.11.8400 | 49.8266 | 78.5283 | 105.2956 | 116.1769 | 72.3714 | 80.5652 | -0.1894 | 0.1328 |
| Tb927.3.4065 | 16.6089 | 9.5186 | 22.5633 | 25.0001 | 21.5574 | 8.7312 | -0.1899 | 0.0616 |
| Tb927.11.9700 | 136.1926 | 76.1486 | 85.2393 | 105.8827 | 85.6138 | 144.8587 | -0.1906 | 0.1467 |
| Tb927.4.1310 | 156.1232 | 209.4087 | 140.3942 | 201.1036 | 190.9373 | 187.7209 | -0.1908 | 0.2681 |
| Tb927.9.10160 | 122.9055 | 83.2876 | 157.9434 | 161.0300 | 142.2791 | 111.5213 | -0.1909 | 0.1713 |
| Tb927.2.4380 | 285.6723 | 271.2795 | 233.1546 | 312.8687 | 307.9634 | 278.6049 | -0.1915 | 0.3860 |
| Tb927.11.12830 | 29.8959 | 16.6575 | 82.7323 | 50.0002 | 42.8069 | 55.5622 | -0.1918 | 0.0833 |
| Tb927.4.430 | 119.5837 | 195.1309 | 175.4927 | 197.7948 | 174.9232 | 192.8803 | -0.1922 | 0.2516 |
| Tb927.3.920 | 26.5742 | 66.6301 | 82.7323 | 49.2649 | 80.3784 | 74.2153 | -0.1926 | 0.1086 |
| Tb927.4.1470 | 5842.9948 | 6520.2269 | 6222.4694 | 7246.7159 | 6809.6857 | 7204.0390 | -0.1930 | 1.4569 |
| Tb927.7.6360 | 63.1136 | 23.7964 | 110.3097 | 70.2208 | 82.5342 | 72.6278 | -0.1947 | 0.0991 |
| Tb927.7.2800 | 49.8266 | 47.5929 | 85.2393 | 73.1620 | 77.2988 | 59.5310 | -0.1950 | 0.1415 |
| Tb927.8.7480 | 325.5335 | 164.1955 | 72.7041 | 218.0155 | 208.7992 | 212.3271 | -0.1953 | 0.1183 |
| Tb927.9.4850 | 325.5335 | 245.1034 | 225.6335 | 354.4130 | 295.6448 | 256.3800 | -0.1954 | 0.2817 |
| Tb927.7.2220 | 518.1962 | 499.7254 | 616.7315 | 643.3845 | 630.7090 | 600.4689 | -0.1962 | 0.5774 |
| Tb927.6.3800 | 76.4007 | 104.7044 | 52.6478 | 89.3385 | 78.2227 | 101.2026 | -0.1969 | 0.1581 |
| Tb927.10.2560 | 36.5395 | 66.6301 | 80.2252 | 85.6621 | 55.1254 | 72.2309 | -0.1970 | 0.1311 |
| Tb927.9.11750 | 112.9402 | 192.7512 | 338.4502 | 262.8685 | 231.2805 | 248.8394 | -0.1972 | 0.1592 |
| Tb927.9.5370 | 59.7919 | 92.8061 | 102.7886 | 99.6327 | 80.0705 | 116.2838 | -0.1973 | 0.1680 |
| Tb927.9.8450 | 295.6376 | 364.0857 | 255.7179 | 338.6041 | 365.8605 | 347.2639 | -0.1976 | 0.3806 |
| Tb927.2.4990 | 39.8612 | 95.1858 | 30.0845 | 50.3678 | 87.1536 | 53.5779 | -0.1995 | 0.0983 |
| Tb927.10.6870 | 385.3254 | 433.0954 | 243.1827 | 357.7218 | 463.4849 | 398.0636 | -0.2013 | 0.2724 |

| | | | | | | | | |
|---|---|---|---|---|---|---|---|---|
| Tb927.11.10060 | 335.4988 | 66.6301 | 208.0842 | 268.3833 | 226.3531 | 202.4052 | -0.2014 | 0.1163 |
| Tb927.9.9670 | 142.8361 | 199.8902 | 270.7602 | 241.9126 | 241.4433 | 227.4082 | -0.2018 | 0.2562 |
| Tb927.5.1030 | 53.1483 | 52.3522 | 10.0282 | 38.2354 | 52.3538 | 41.2748 | -0.2025 | 0.0877 |
| Tb927.6.3550 | 3.3218 | 21.4168 | 5.0141 | 13.9706 | 16.3221 | 4.7625 | -0.2028 | 0.0472 |
| Tb927.8.1670 | 152.8015 | 230.8255 | 225.6335 | 230.8831 | 229.7407 | 246.8550 | -0.2028 | 0.3171 |
| Tb927.1.1150 | 232.5240 | 271.2795 | 223.1264 | 231.2508 | 329.5208 | 277.0174 | -0.2030 | 0.3080 |
| Tb927.10.11830 | 46.5048 | 16.6575 | 2.5070 | 13.2353 | 16.0141 | 44.8467 | -0.2031 | 0.0516 |
| Tb927.3.2630 | 69.7572 | 26.1761 | 47.6337 | 48.5296 | 64.0564 | 50.0060 | -0.2054 | 0.1211 |
| Tb927.11.350 | 199.3062 | 211.7884 | 152.9293 | 206.9860 | 231.5884 | 210.7396 | -0.2055 | 0.3281 |
| Tb927.7.5500 | 63.1136 | 223.6866 | 190.5349 | 173.5300 | 202.9479 | 178.9897 | -0.2056 | 0.1432 |
| Tb927.5.1860 | 53.1483 | 178.4734 | 125.3519 | 144.1181 | 152.4419 | 119.8557 | -0.2063 | 0.1428 |
| Tb927.10.9820 | 172.7321 | 138.0194 | 87.7463 | 166.1770 | 113.9464 | 177.0054 | -0.2068 | 0.1822 |
| Tb927.9.9720 | 142.8361 | 154.6769 | 67.6900 | 162.1329 | 126.2650 | 132.1587 | -0.2076 | 0.1741 |
| Tb927.11.1590 | 249.1328 | 195.1309 | 418.6754 | 364.7071 | 340.2995 | 292.8923 | -0.2081 | 0.2223 |
| Tb927.11.9810 | 627.8147 | 383.1228 | 506.4218 | 523.8988 | 614.6949 | 606.4220 | -0.2088 | 0.3724 |
| Tb927.5.1160 | 112.9402 | 133.2601 | 195.5490 | 175.7359 | 167.2241 | 171.0523 | -0.2088 | 0.2557 |
| Tb927.11.3460 | 332.1771 | 140.3990 | 243.1827 | 272.4274 | 271.0078 | 277.8111 | -0.2095 | 0.2178 |
| Tb927.3.5000 | 79.7225 | 90.4265 | 127.8590 | 119.8534 | 107.1712 | 120.2525 | -0.2108 | 0.2252 |
| Tb927.1.1560 | 342.1424 | 349.8078 | 541.5203 | 469.1192 | 486.2741 | 476.2476 | -0.2110 | 0.3603 |
| Tb927.9.4960 | 73.0790 | 49.9725 | 30.0845 | 42.2796 | 65.5962 | 67.0715 | -0.2112 | 0.1241 |
| Tb927.9.7100 | 66.4354 | 83.2876 | 27.5774 | 62.1326 | 70.2156 | 72.6278 | -0.2114 | 0.1305 |
| Tb927.5.3490 | 431.8302 | 444.9936 | 476.3373 | 490.8105 | 567.8844 | 509.9818 | -0.2117 | 0.6094 |
| Tb927.11.2960 | 56.4701 | 135.6398 | 110.3097 | 108.0886 | 137.3517 | 109.1401 | -0.2119 | 0.1739 |
| Tb927.10.9010 | 16.6089 | 35.6947 | 25.0704 | 24.6324 | 32.0282 | 34.5280 | -0.2130 | 0.1051 |
| Tb927.11.15170 | 202.6280 | 138.0194 | 162.9575 | 198.1624 | 209.1071 | 171.8460 | -0.2136 | 0.3020 |
| Tb927.4.4940 | 73.0790 | 85.6672 | 67.6900 | 122.0592 | 75.1431 | 65.8809 | -0.2141 | 0.1589 |
| Tb927.3.1890 | 205.9498 | 237.9645 | 172.9857 | 216.1772 | 237.4397 | 262.7299 | -0.2141 | 0.3472 |
| Tb927.5.1380 | 322.2118 | 290.3167 | 220.6194 | 388.6043 | 290.1015 | 284.5580 | -0.2142 | 0.3147 |
| Tb927.11.6770 | 249.1328 | 309.3538 | 273.2672 | 329.7805 | 313.5067 | 326.2296 | -0.2143 | 0.4914 |
| Tb927.5.3830 | 272.3852 | 257.0016 | 225.6335 | 322.0599 | 251.6061 | 300.8297 | -0.2149 | 0.3888 |
| Tb927.11.10330 | 93.0096 | 49.9725 | 67.6900 | 92.2797 | 60.3608 | 89.2964 | -0.2151 | 0.1600 |
| Tb927.7.3770 | 132.8708 | 71.3893 | 117.8308 | 116.9122 | 119.4898 | 134.1431 | -0.2155 | 0.2175 |
| Tb927.4.4960 | 235.8457 | 230.8255 | 258.2250 | 291.5451 | 246.0627 | 305.5922 | -0.2165 | 0.4102 |
| Tb927.11.1150 | 335.4988 | 304.5945 | 393.6050 | 327.9423 | 455.7858 | 417.5104 | -0.2168 | 0.3794 |
| Tb927.2.1170 | 3.3218 | 4.7593 | 5.0141 | 4.7794 | 5.8513 | 4.7625 | -0.2172 | 0.0456 |
| Tb927.10.10620 | 132.8708 | 180.8530 | 386.0839 | 306.2510 | 239.5955 | 271.4611 | -0.2173 | 0.1714 |
| Tb927.10.8610 | 53.1483 | 187.9919 | 320.9009 | 245.5891 | 241.7512 | 169.8617 | -0.2178 | 0.1168 |
| Tb927.11.4040 | 239.1675 | 102.3247 | 115.3238 | 174.6329 | 151.8259 | 198.8334 | -0.2179 | 0.1822 |
| Tb927.9.14070 | 16.6089 | 42.8336 | 82.7323 | 45.2207 | 45.8865 | 76.5965 | -0.2183 | 0.0985 |
| Tb927.7.1300 | 156.1232 | 195.1309 | 265.7461 | 318.3834 | 196.4806 | 206.3740 | -0.2188 | 0.2250 |
| Tb927.9.14030 | 26.5742 | 73.7690 | 35.0985 | 75.7356 | 39.7273 | 44.4498 | -0.2206 | 0.1089 |
| Tb927.8.2430 | 458.4044 | 221.3070 | 283.2953 | 386.7660 | 388.9577 | 338.5327 | -0.2213 | 0.2697 |
| Tb927.3.5090 | 179.3756 | 83.2876 | 145.4082 | 141.1770 | 178.0028 | 152.0024 | -0.2215 | 0.2136 |
| Tb927.5.3310 | 727.4678 | 687.7174 | 676.9004 | 771.3262 | 879.2354 | 785.0148 | -0.2217 | 0.8311 |
| Tb927.9.10660 | 53.1483 | 59.4911 | 47.6337 | 61.3973 | 74.8351 | 50.7997 | -0.2230 | 0.1700 |
| Tb927.10.15890 | 29.8959 | 11.8982 | 20.0563 | 26.1030 | 23.0973 | 21.4311 | -0.2232 | 0.0980 |
| Tb927.3.5110 | 3.3218 | 4.7593 | 22.5633 | 8.8236 | 17.2459 | 10.3187 | -0.2233 | 0.0561 |
| Tb927.9.7960 | 69.7572 | 116.6026 | 160.4505 | 125.3681 | 156.4454 | 126.9994 | -0.2235 | 0.2018 |
| Tb927.4.1700 | 66.4354 | 157.0566 | 90.2534 | 138.6034 | 114.5624 | 117.4744 | -0.2243 | 0.1867 |
| Tb927.11.8080 | 56.4701 | 59.4911 | 65.1830 | 76.4708 | 64.0564 | 71.8340 | -0.2248 | 0.2052 |
| Tb927.6.1240 | 69.7572 | 118.9822 | 30.0845 | 106.6180 | 67.7519 | 82.1527 | -0.2248 | 0.1223 |
| Tb927.11.6960 | 259.0981 | 395.0210 | 210.5912 | 375.3689 | 326.1332 | 312.3391 | -0.2253 | 0.2934 |
| Tb927.7.4720 | 36.5395 | 40.4540 | 52.6478 | 46.3237 | 58.8210 | 47.2279 | -0.2259 | 0.1596 |
| Tb927.10.14160 | 275.7070 | 249.8627 | 476.3373 | 396.6925 | 371.7118 | 406.0011 | -0.2260 | 0.2920 |
| Tb927.4.480 | 1328.7083 | 1351.6383 | 1321.2093 | 1413.2401 | 1650.3756 | 1617.6544 | -0.2262 | 1.0684 |
| Tb927.6.3910 | 116.2620 | 76.1486 | 122.8449 | 137.5005 | 139.8154 | 89.6933 | -0.2263 | 0.2034 |
| Tb927.10.6400 | 172.7321 | 138.0194 | 243.1827 | 227.2067 | 200.4841 | 221.4551 | -0.2277 | 0.2966 |
| Tb927.9.14990 | 76.4007 | 40.4540 | 5.0141 | 56.9855 | 45.2706 | 38.4967 | -0.2288 | 0.0809 |
| Tb927.1.1310 | 179.3756 | 173.7141 | 120.3378 | 173.5300 | 182.9302 | 196.4521 | -0.2296 | 0.3307 |
| Tb927.10.11050 | 272.3852 | 273.6592 | 167.9716 | 257.7215 | 242.0592 | 335.7546 | -0.2298 | 0.2923 |
| Tb927.9.11930 | 66.4354 | 52.3522 | 62.6760 | 76.4708 | 58.5130 | 76.9934 | -0.2300 | 0.1969 |
| Tb927.3.3480 | 398.6125 | 361.7060 | 62.6760 | 373.5307 | 323.0536 | 267.0955 | -0.2308 | 0.1220 |
| Tb927.8.6130 | 209.2716 | 190.3716 | 82.7323 | 163.2359 | 225.4292 | 174.6241 | -0.2309 | 0.1937 |
| Tb927.7.1550 | 106.2967 | 228.4459 | 338.4502 | 278.3098 | 239.2875 | 277.8111 | -0.2312 | 0.1917 |
| Tb927.8.2440 | 6.6435 | 54.7318 | 12.5352 | 26.1030 | 35.1078 | 27.3842 | -0.2318 | 0.0775 |
| Tb927.11.5420 | 86.3660 | 90.4265 | 132.8730 | 128.6769 | 99.7801 | 137.3181 | -0.2327 | 0.2370 |
| Tb927.11.15090 | 551.4139 | 749.5881 | 824.8156 | 841.5470 | 841.3559 | 825.8927 | -0.2328 | 0.5947 |
| Tb927.3.4370 | 99.6531 | 168.9548 | 203.0701 | 193.7507 | 160.4489 | 205.5802 | -0.2334 | 0.2544 |
| Tb927.10.10380 | 265.7417 | 295.0760 | 288.3094 | 320.5893 | 328.2889 | 352.4232 | -0.2337 | 0.5880 |
| Tb927.10.14370 | 162.7668 | 345.0485 | 223.1264 | 295.9569 | 315.9704 | 253.6019 | -0.2340 | 0.2692 |
| Tb927.10.10170 | 265.7417 | 240.3441 | 260.7320 | 318.0158 | 268.5440 | 314.7203 | -0.2350 | 0.5033 |
| Tb927.5.1200 | 415.2213 | 454.5122 | 188.0279 | 374.2660 | 455.4778 | 414.3354 | -0.2363 | 0.2473 |
| Tb927.9.10490 | 83.0443 | 95.1858 | 60.1689 | 98.5297 | 102.8598 | 79.3746 | -0.2374 | 0.2254 |
| Tb927.10.11010 | 152.8015 | 276.0388 | 115.3238 | 226.4714 | 194.9408 | 223.8364 | -0.2394 | 0.2251 |

| | | | | | | | | |
|---|---|---|---|---|---|---|---|---|
| Tb927.11.2200 | 215.9151 | 380.7432 | 391.0980 | 422.7956 | 335.9880 | 415.1292 | -0.2397 | 0.3342 |
| Tb927.4.3330 | 3.3218 | 26.1761 | 27.5774 | 29.0442 | 14.7822 | 25.3999 | -0.2404 | 0.0827 |
| Tb927.9.12280 | 3.3218 | 35.6947 | 45.1267 | 39.3384 | 24.9450 | 37.3061 | -0.2409 | 0.0877 |
| Tb927.10.1020 | 132.8708 | 104.7044 | 30.0845 | 88.2356 | 135.1959 | 90.4870 | -0.2411 | 0.1322 |
| Tb927.3.2650 | 544.7704 | 290.3167 | 403.6332 | 547.4283 | 454.8619 | 454.0227 | -0.2415 | 0.3582 |
| Tb927.8.5900 | 36.5395 | 52.3522 | 27.5774 | 44.1178 | 34.7999 | 59.5310 | -0.2416 | 0.1399 |
| Tb927.10.4790 | 29.8959 | 49.9725 | 32.5915 | 45.5884 | 45.2706 | 43.6560 | -0.2427 | 0.1624 |
| Tb927.8.2030 | 43.1830 | 61.8708 | 2.5070 | 40.8090 | 33.5680 | 52.7841 | -0.2429 | 0.0792 |
| Tb927.11.8240 | 252.4546 | 178.4734 | 157.9434 | 225.0008 | 265.1564 | 200.8177 | -0.2429 | 0.3329 |
| Tb927.4.2970 | 122.9055 | 159.4362 | 50.1408 | 102.2062 | 158.2932 | 132.9525 | -0.2442 | 0.1655 |
| Tb927.6.850 | 152.8015 | 107.0840 | 100.2815 | 154.4123 | 132.1163 | 135.7306 | -0.2443 | 0.3050 |
| Tb927.8.2940 | 59.7919 | 45.2133 | 37.6056 | 70.5885 | 51.1219 | 45.6404 | -0.2449 | 0.1680 |
| Tb927.11.7475 | 445.1173 | 328.3910 | 177.9997 | 352.9424 | 343.9951 | 427.8291 | -0.2481 | 0.2626 |
| Tb927.10.11900 | 26.5742 | 47.5929 | 30.0845 | 27.9413 | 66.5201 | 30.1623 | -0.2482 | 0.1154 |
| Tb927.11.11620 | 102.9749 | 133.2601 | 180.5068 | 164.7064 | 149.0543 | 185.3397 | -0.2487 | 0.3031 |
| Tb927.9.2730 | 73.0790 | 330.7706 | 416.1684 | 349.2659 | 280.5546 | 349.2483 | -0.2490 | 0.1477 |
| Tb927.7.2190 | 152.8015 | 142.7787 | 157.9434 | 158.0888 | 200.4841 | 179.7835 | -0.2491 | 0.3903 |
| Tb927.8.5950 | 46.5048 | 4.7593 | 70.1971 | 22.0589 | 55.1254 | 66.6747 | -0.2499 | 0.0806 |
| Tb927.11.7212 | 149.4797 | 171.3344 | 127.8590 | 156.2505 | 184.1621 | 193.6740 | -0.2500 | 0.3697 |
| Tb927.2.1250 | 159.4450 | 78.5283 | 195.5490 | 160.2947 | 170.6117 | 182.9585 | -0.2506 | 0.2320 |
| Tb927.7.5050 | 93.0096 | 38.0743 | 132.8730 | 118.0151 | 92.6970 | 102.7901 | -0.2524 | 0.1651 |
| Tb927.8.6660 | 46.5048 | 114.2230 | 47.6337 | 102.2062 | 84.3820 | 64.2934 | -0.2537 | 0.1600 |
| Tb927.7.6690 | 19.9306 | 49.9725 | 15.0422 | 29.4119 | 30.7963 | 42.4654 | -0.2537 | 0.1135 |
| Tb927.11.1360 | 46.5048 | 95.1858 | 42.6197 | 72.0591 | 80.3784 | 69.8497 | -0.2559 | 0.1843 |
| Tb927.9.6390 | 179.3756 | 80.9079 | 82.7323 | 150.3682 | 143.8189 | 110.3307 | -0.2578 | 0.2126 |
| Tb927.5.3820 | 49.8266 | 104.7044 | 137.8871 | 113.6033 | 109.0190 | 131.3650 | -0.2578 | 0.2122 |
| Tb927.10.4100 | 69.7572 | 71.3893 | 25.0704 | 79.7797 | 64.6723 | 53.1810 | -0.2581 | 0.1567 |
| Tb927.9.15080 | 554.7357 | 549.6980 | 546.5344 | 656.9875 | 619.3143 | 698.4965 | -0.2584 | 1.0114 |
| Tb927.10.15590 | 16.6089 | 19.0372 | 10.0282 | 23.5295 | 14.7822 | 16.2718 | -0.2589 | 0.1005 |
| Tb927.10.7540 | 142.8361 | 116.6026 | 82.7323 | 146.3240 | 134.8879 | 125.0150 | -0.2600 | 0.3107 |
| Tb927.3.3390 | 102.9749 | 142.7787 | 140.3942 | 136.3975 | 171.2276 | 158.7492 | -0.2616 | 0.3579 |
| Tb927.6.680 | 285.6723 | 38.0743 | 97.7745 | 169.4859 | 184.4701 | 146.8430 | -0.2622 | 0.1236 |
| Tb927.10.10690 | 33.2177 | 26.1761 | 52.6478 | 37.5001 | 53.5856 | 43.6560 | -0.2642 | 0.1611 |
| Tb927.11.13640 | 338.8206 | 228.4459 | 323.4080 | 332.7217 | 421.2939 | 311.1484 | -0.2645 | 0.4331 |
| Tb927.10.12250 | 186.0192 | 133.2601 | 230.6475 | 168.3829 | 254.9937 | 236.5363 | -0.2653 | 0.3086 |
| Tb927.8.640 | 39.8612 | 9.5186 | 47.6337 | 47.7943 | 36.3397 | 31.3530 | -0.2653 | 0.1161 |
| Tb927.3.5360 | 202.6280 | 130.8805 | 92.7604 | 146.3240 | 179.8506 | 180.9741 | -0.2658 | 0.2755 |
| Tb927.11.4270 | 352.1077 | 173.7141 | 328.4220 | 323.5305 | 327.9810 | 370.6794 | -0.2662 | 0.3441 |
| Tb927.11.15350 | 49.8266 | 33.3150 | 57.6619 | 51.1031 | 53.2777 | 64.2934 | -0.2663 | 0.1993 |
| Tb927.11.16770 | 73.0790 | 178.4734 | 10.0282 | 119.8534 | 97.6244 | 98.0276 | -0.2664 | 0.0981 |
| Tb927.11.6250 | 9.9653 | 23.7964 | 25.0704 | 30.5148 | 11.3946 | 30.1623 | -0.2666 | 0.0979 |
| Tb927.3.4740 | 139.5144 | 230.8255 | 137.8871 | 221.6919 | 186.0099 | 207.9615 | -0.2673 | 0.3469 |
| Tb927.11.1910 | 923.4523 | 559.2165 | 664.3652 | 916.9149 | 793.6216 | 864.7863 | -0.2686 | 0.5650 |
| Tb927.11.8165 | 89.6878 | 40.4540 | 87.7463 | 58.8237 | 104.3996 | 97.2339 | -0.2688 | 0.1823 |
| Tb927.11.9100 | 687.6065 | 1218.3782 | 1100.5899 | 1168.3863 | 1292.8302 | 1173.1566 | -0.2691 | 0.5318 |
| Tb927.10.1615 | 235.8457 | 447.3732 | 188.0279 | 349.6335 | 350.1543 | 354.4076 | -0.2698 | 0.2910 |
| Tb927.9.15030 | 49.8266 | 73.7690 | 67.6900 | 84.1915 | 80.0705 | 68.6590 | -0.2703 | 0.2591 |
| Tb927.7.6090 | 79.7225 | 95.1858 | 80.2252 | 110.2945 | 97.0085 | 101.5995 | -0.2704 | 0.3311 |
| Tb927.11.4980 | 73.0790 | 59.4911 | 92.7604 | 93.7503 | 85.9218 | 92.0745 | -0.2705 | 0.2849 |
| Tb927.5.1510 | 189.3409 | 154.6769 | 107.8027 | 183.4565 | 188.1656 | 169.4648 | -0.2719 | 0.3726 |
| Tb927.7.570 | 96.3314 | 233.2052 | 77.7182 | 152.2064 | 205.7195 | 136.5243 | -0.2721 | 0.1883 |
| Tb927.10.11610 | 166.0885 | 306.9742 | 373.5487 | 337.5012 | 317.2023 | 374.6481 | -0.2721 | 0.3363 |
| Tb927.4.4330 | 162.7668 | 390.2618 | 421.1825 | 406.9867 | 371.0958 | 406.7948 | -0.2737 | 0.2914 |
| Tb927.11.7695 | 26.5742 | 38.0743 | 57.6619 | 63.9708 | 28.9486 | 56.7528 | -0.2760 | 0.1463 |
| Tb927.11.4530 | 122.9055 | 280.7981 | 203.0701 | 261.7656 | 230.3566 | 250.0300 | -0.2775 | 0.3267 |
| Tb927.11.780 | 322.2118 | 330.7706 | 295.8305 | 381.2513 | 395.1170 | 373.4575 | -0.2781 | 0.8501 |
| Tb927.1.1730 | 56.4701 | 40.4540 | 30.0845 | 52.9414 | 60.6688 | 38.4967 | -0.2795 | 0.1827 |
| Tb927.1.1790 | 508.2309 | 728.1713 | 749.6045 | 784.9291 | 809.0197 | 830.6552 | -0.2811 | 0.7653 |
| Tb927.10.7675 | 3753.6010 | 3852.6450 | 3818.2196 | 4663.6189 | 4519.0543 | 4710.4858 | -0.2817 | 3.7986 |
| Tb927.5.770 | 63.1136 | 57.1115 | 75.2112 | 62.1326 | 84.6899 | 90.8839 | -0.2820 | 0.2563 |
| Tb927.7.4870 | 93.0096 | 69.0097 | 62.6760 | 90.4415 | 75.4510 | 105.1713 | -0.2830 | 0.2782 |
| Tb927.11.6290 | 29.8959 | 33.3150 | 15.0422 | 32.3531 | 28.0247 | 34.5280 | -0.2830 | 0.1504 |
| Tb927.9.16070 | 79.7225 | 38.0743 | 52.6478 | 78.3091 | 33.2600 | 94.0589 | -0.2833 | 0.1506 |
| Tb927.4.950 | 43.1830 | 28.5557 | 25.0704 | 37.1325 | 49.5821 | 29.3686 | -0.2835 | 0.1616 |
| Tb927.2.5630 | 13.2871 | 14.2779 | 27.5774 | 14.7059 | 26.7928 | 26.1936 | -0.2836 | 0.1163 |
| Tb927.10.11890 | 126.2273 | 30.9354 | 87.7463 | 109.1915 | 86.5377 | 98.8214 | -0.2842 | 0.1767 |
| Tb927.3.1840 | 355.4295 | 287.9370 | 366.0276 | 438.2368 | 342.1473 | 447.2759 | -0.2848 | 0.6013 |
| Tb927.7.2380 | 36.5395 | 85.6672 | 95.2675 | 98.5297 | 76.9908 | 93.6620 | -0.2858 | 0.2250 |
| Tb927.3.1600 | 122.9055 | 92.8061 | 115.3238 | 144.8534 | 116.1022 | 140.8899 | -0.2866 | 0.3815 |
| Tb927.10.9760 | 89.6878 | 90.4265 | 155.4364 | 164.3388 | 105.3235 | 141.6837 | -0.2871 | 0.2767 |
| Tb927.9.10850 | 43.1830 | 71.3893 | 45.1267 | 70.2208 | 67.7519 | 58.7372 | -0.2872 | 0.2401 |
| Tb927.7.220 | 86.3660 | 135.6398 | 162.9575 | 133.8240 | 180.7745 | 159.5430 | -0.2876 | 0.3310 |
| Tb927.8.7380 | 6.6435 | 26.1761 | 7.5211 | 14.3383 | 15.0902 | 21.0343 | -0.2878 | 0.0949 |
| Tb927.7.6470 | 1285.5253 | 1175.5446 | 992.7872 | 1475.3727 | 1370.1290 | 1362.0682 | -0.2879 | 1.2522 |

| | | | | | | | | |
|---|---|---|---|---|---|---|---|---|
| Tb927.7.2690 | 69.7572 | 45.2133 | 42.6197 | 77.5738 | 51.4299 | 61.1184 | -0.2883 | 0.2194 |
| Tb927.9.10150 | 46.5048 | 71.3893 | 60.1689 | 88.2356 | 64.6723 | 66.6747 | -0.2884 | 0.2527 |
| Tb927.10.2380 | 33.2177 | 33.3150 | 45.1267 | 47.7943 | 48.9662 | 40.0842 | -0.2888 | 0.2080 |
| Tb927.7.6990 | 169.4103 | 247.4831 | 92.7604 | 193.3830 | 229.4327 | 201.2146 | -0.2903 | 0.2787 |
| Tb927.10.11680 | 66.4354 | 28.5557 | 85.2393 | 90.4415 | 59.1290 | 69.8497 | -0.2906 | 0.1856 |
| Tb927.11.13210 | 780.6161 | 585.3926 | 589.1540 | 790.4439 | 864.4531 | 727.4682 | -0.2917 | 0.8498 |
| Tb927.10.15470 | 308.9247 | 323.6317 | 335.9432 | 405.5161 | 394.8090 | 387.3481 | -0.2918 | 0.9591 |
| Tb927.4.2740 | 109.6184 | 183.2327 | 132.8730 | 227.2067 | 186.6258 | 109.9338 | -0.2920 | 0.2649 |
| Tb927.11.7070 | 79.7225 | 152.2973 | 135.3801 | 120.5886 | 188.4736 | 144.8587 | -0.2921 | 0.2938 |
| Tb927.11.16040 | 435.1520 | 594.9112 | 569.0977 | 613.2374 | 631.9408 | 724.2933 | -0.2936 | 0.8164 |
| Tb927.1.110 | 16.6089 | 16.6575 | 25.0704 | 31.6178 | 12.9345 | 27.3842 | -0.2936 | 0.1190 |
| Tb927.11.12940 | 83.0443 | 102.3247 | 32.5915 | 81.2503 | 68.9838 | 116.6807 | -0.2937 | 0.1860 |
| Tb927.7.6210 | 219.2369 | 330.7706 | 240.6757 | 279.0451 | 357.2375 | 338.1358 | -0.2941 | 0.5176 |
| Tb927.11.4720 | 96.3314 | 28.5557 | 20.0563 | 48.8972 | 67.4440 | 57.5466 | -0.2944 | 0.1367 |
| Tb927.8.4810 | 830.4427 | 552.0776 | 584.1400 | 820.2234 | 773.2960 | 806.8428 | -0.2949 | 0.7609 |
| Tb927.11.8510 | 6.6435 | 4.7593 | 5.0141 | 5.1471 | 8.0070 | 6.7468 | -0.2957 | 0.0724 |
| Tb927.11.5180 | 282.3505 | 147.5380 | 75.2112 | 245.5891 | 196.1727 | 173.4335 | -0.2965 | 0.2138 |
| Tb927.7.630 | 142.8361 | 168.9548 | 198.0560 | 211.3978 | 210.0310 | 208.7552 | -0.2969 | 0.5724 |
| Tb927.8.3080 | 46.5048 | 38.0743 | 30.0845 | 35.2942 | 47.7343 | 56.7528 | -0.2974 | 0.1969 |
| Tb927.9.3540 | 126.2273 | 257.0016 | 97.7745 | 192.6477 | 222.9655 | 178.5929 | -0.2979 | 0.2659 |
| Tb927.7.5640 | 212.5933 | 152.2973 | 278.2813 | 282.3539 | 224.8132 | 283.7642 | -0.2992 | 0.4166 |
| Tb927.10.4880 | 674.3195 | 768.6253 | 636.7878 | 894.1207 | 789.9260 | 878.6769 | -0.2992 | 1.2069 |
| Tb927.11.970 | 13.2871 | 95.1858 | 7.5211 | 33.4560 | 45.8865 | 65.0872 | -0.2996 | 0.0928 |
| Tb927.8.3050 | 169.4103 | 52.3522 | 117.8308 | 134.9269 | 121.0296 | 157.5586 | -0.2996 | 0.2304 |
| Tb927.11.4070 | 96.3314 | 104.7044 | 160.4505 | 147.0593 | 140.4313 | 160.3367 | -0.3002 | 0.3866 |
| Tb927.10.10820 | 179.3756 | 90.4265 | 52.6478 | 146.3240 | 135.5039 | 110.3307 | -0.3005 | 0.2151 |
| Tb927.2.2490 | 16.6089 | 19.0372 | 2.5070 | 15.0736 | 11.3946 | 20.2405 | -0.3009 | 0.0934 |
| Tb927.4.4980 | 49.8266 | 73.7690 | 37.6056 | 71.3238 | 57.8971 | 70.6434 | -0.3021 | 0.2428 |
| Tb927.11.5570 | 36.5395 | 16.6575 | 57.6619 | 44.8531 | 41.5751 | 50.0060 | -0.3028 | 0.1677 |
| Tb927.10.2920 | 63.1136 | 54.7318 | 72.7041 | 66.5443 | 99.1642 | 69.0559 | -0.3036 | 0.2711 |
| Tb927.3.4390 | 29.8959 | 33.3150 | 60.1689 | 57.7208 | 61.5927 | 34.1311 | -0.3053 | 0.1816 |
| Tb927.11.16880 | 33.2177 | 16.6575 | 10.0282 | 15.8089 | 35.4158 | 21.0343 | -0.3056 | 0.1168 |
| Tb927.9.13610 | 1245.6640 | 980.4137 | 1183.3221 | 1466.1815 | 1374.4405 | 1364.0526 | -0.3059 | 1.4408 |
| Tb927.5.2660 | 49.8266 | 42.8336 | 25.0704 | 47.4266 | 34.4919 | 62.7059 | -0.3072 | 0.1862 |
| Tb927.4.5120 | 225.8804 | 192.7512 | 147.9153 | 218.0155 | 232.8203 | 246.0613 | -0.3079 | 0.5607 |
| Tb927.11.8790 | 209.2716 | 161.8158 | 313.3798 | 222.4272 | 283.9422 | 341.7077 | -0.3082 | 0.3678 |
| Tb927.7.3800 | 6.6435 | 57.1115 | 60.1689 | 55.8825 | 49.2741 | 51.1966 | -0.3082 | 0.1381 |
| Tb927.10.2130 | 106.2967 | 85.6672 | 127.8590 | 126.1034 | 156.1374 | 113.1088 | -0.3085 | 0.3701 |
| Tb927.9.4390 | 116.2620 | 64.2504 | 208.0842 | 150.7358 | 162.2967 | 168.6710 | -0.3094 | 0.2474 |
| Tb927.10.14480 | 69.7572 | 88.0469 | 12.5352 | 73.5297 | 73.9112 | 63.1028 | -0.3094 | 0.1474 |
| Tb927.8.4940 | 69.7572 | 38.0743 | 20.0563 | 53.6767 | 37.8795 | 64.2934 | -0.3099 | 0.1676 |
| Tb927.3.3090 | 13.2871 | 4.7593 | 52.6478 | 19.1177 | 51.4299 | 17.4624 | -0.3100 | 0.0903 |
| Tb927.9.7200 | 641.1018 | 711.5138 | 797.2382 | 945.9591 | 834.8887 | 892.1705 | -0.3101 | 1.2895 |
| Tb927.9.13580 | 322.2118 | 366.4653 | 330.9291 | 411.3985 | 424.3735 | 432.1947 | -0.3107 | 1.0630 |
| Tb927.11.16020 | 1009.8183 | 1080.3588 | 1017.8576 | 1230.1513 | 1213.9915 | 1414.8523 | -0.3108 | 1.6196 |
| Tb927.2.4410 | 441.7955 | 414.0582 | 383.5769 | 495.5899 | 491.5095 | 548.4785 | -0.3122 | 1.1081 |
| Tb927.8.3370 | 199.3062 | 287.9370 | 67.6900 | 241.1773 | 179.5426 | 268.6830 | -0.3126 | 0.2152 |
| Tb927.11.10300 | 279.0287 | 187.9919 | 112.8167 | 211.3978 | 239.9035 | 264.3174 | -0.3149 | 0.3428 |
| Tb927.1.870 | 332.1771 | 356.9467 | 496.3936 | 485.6634 | 489.3538 | 505.2193 | -0.3152 | 0.7695 |
| Tb927.9.7060 | 73.0790 | 61.8708 | 45.1267 | 76.1032 | 62.2086 | 84.1371 | -0.3153 | 0.2877 |
| Tb927.5.2030 | 66.4354 | 42.8336 | 35.0985 | 38.9707 | 85.3058 | 53.1810 | -0.3156 | 0.1909 |
| Tb927.11.15150 | 448.4391 | 299.8353 | 203.0701 | 349.6335 | 419.4461 | 409.5730 | -0.3181 | 0.4251 |
| Tb927.8.7030 | 189.3409 | 159.4362 | 140.3942 | 194.1183 | 231.5884 | 180.5772 | -0.3186 | 0.5361 |
| Tb927.2.4925 | 415.2213 | 406.9193 | 320.9009 | 512.1341 | 492.1254 | 418.3042 | -0.3190 | 0.8342 |
| Tb927.9.4755 | 146.1579 | 123.7415 | 145.4082 | 163.2359 | 178.9267 | 174.2273 | -0.3191 | 0.5868 |
| Tb927.11.9540 | 39.8612 | 71.3893 | 57.6619 | 69.4855 | 83.7660 | 59.9278 | -0.3193 | 0.2742 |
| Tb927.10.13470 | 139.5144 | 202.2698 | 270.7602 | 267.6480 | 280.2467 | 221.8520 | -0.3198 | 0.4462 |
| Tb927.3.4780 | 172.7321 | 187.9919 | 137.8871 | 204.0448 | 221.4257 | 196.4521 | -0.3202 | 0.6033 |
| Tb927.7.5110 | 362.0730 | 306.9742 | 183.0138 | 383.4572 | 366.4764 | 308.7672 | -0.3202 | 0.4657 |
| Tb927.2.5010 | 670.9977 | 494.9661 | 711.9989 | 781.2527 | 836.1205 | 722.3089 | -0.3203 | 0.9091 |
| Tb927.8.3690 | 325.5335 | 235.5848 | 290.8165 | 326.8394 | 356.0056 | 375.0450 | -0.3204 | 0.7779 |
| Tb927.5.2690 | 923.4523 | 737.6899 | 864.9283 | 976.8416 | 1079.7195 | 1090.2102 | -0.3210 | 1.4180 |
| Tb927.5.3090 | 504.9092 | 416.4378 | 559.0696 | 570.2225 | 657.8097 | 618.7250 | -0.3211 | 0.9925 |
| Tb927.8.2685 | 465.0479 | 249.8627 | 350.9854 | 462.8692 | 430.2248 | 431.7978 | -0.3235 | 0.5795 |
| Tb927.10.13770 | 322.2118 | 268.8999 | 200.5631 | 338.6041 | 299.6483 | 347.2639 | -0.3241 | 0.6359 |
| Tb927.4.5080 | 56.4701 | 4.7593 | 30.0845 | 34.1913 | 41.8830 | 35.7186 | -0.3241 | 0.1220 |
| Tb927.7.2080 | 73.0790 | 40.4540 | 47.6337 | 52.2061 | 76.3749 | 70.2465 | -0.3243 | 0.2589 |
| Tb927.10.11530 | 724.1460 | 690.0970 | 1093.0688 | 974.6357 | 1070.1727 | 1098.9414 | -0.3245 | 0.7695 |
| Tb927.11.14140 | 59.7919 | 57.1115 | 17.5493 | 53.3090 | 61.2847 | 52.3872 | -0.3252 | 0.1969 |
| Tb927.10.2620 | 26.5742 | 40.4540 | 25.0704 | 41.5443 | 38.8034 | 36.1154 | -0.3269 | 0.2158 |
| Tb927.6.130 | 16.6089 | 16.6575 | 15.0422 | 8.4559 | 25.5610 | 26.5905 | -0.3290 | 0.1181 |
| Tb927.3.2490 | 242.4893 | 266.5202 | 228.1405 | 307.7216 | 296.5687 | 323.4515 | -0.3298 | 0.9103 |
| Tb927.10.6510 | 149.4797 | 154.6769 | 243.1827 | 216.1772 | 219.8858 | 255.1893 | -0.3304 | 0.5100 |
| Tb927.5.450 | 6.6435 | 4.7593 | 25.0704 | 20.2207 | 19.7097 | 6.3500 | -0.3310 | 0.0914 |

| | | | | | | | | |
|---|---|---|---|---|---|---|---|---|
| Tb927.7.2600 | 29.8959 | 11.8982 | 40.1126 | 39.7060 | 37.2636 | 25.3999 | -0.3320 | 0.1618 |
| Tb927.7.2105 | 288.9941 | 383.1228 | 253.2109 | 377.5748 | 375.7153 | 415.1292 | -0.3323 | 0.7481 |
| Tb927.5.3810 | 176.0539 | 171.3344 | 288.3094 | 276.4715 | 312.5828 | 213.5177 | -0.3329 | 0.4441 |
| Tb927.7.4320 | 53.1483 | 59.4911 | 77.7182 | 81.2503 | 86.5377 | 73.4215 | -0.3333 | 0.3517 |
| Tb927.2.2590 | 166.0885 | 214.1680 | 120.3378 | 241.1773 | 195.2488 | 195.2615 | -0.3334 | 0.4710 |
| Tb927.10.4230 | 421.8649 | 514.0033 | 436.2247 | 598.5315 | 551.5624 | 584.9908 | -0.3337 | 1.2737 |
| Tb927.11.3270 | 23.2524 | 42.8336 | 60.1689 | 49.6325 | 46.1945 | 65.8809 | -0.3343 | 0.2223 |
| Tb927.11.16910 | 358.7512 | 366.4653 | 283.2953 | 431.6191 | 417.9063 | 419.8917 | -0.3344 | 1.0254 |
| Tb927.10.10470 | 3.3218 | 4.7593 | 2.5070 | 3.6765 | 4.6195 | 5.1593 | -0.3366 | 0.0674 |
| Tb927.11.270 | 395.2907 | 468.7900 | 361.0135 | 521.6930 | 469.9521 | 558.7972 | -0.3370 | 0.9997 |
| Tb927.10.7670 | 1282.2035 | 1187.4428 | 1208.3925 | 1612.5055 | 1553.0592 | 1473.5895 | -0.3371 | 2.6018 |
| Tb927.1.1580 | 106.2967 | 102.3247 | 87.7463 | 129.7799 | 94.5448 | 149.6211 | -0.3373 | 0.3898 |
| Tb927.4.4500 | 471.6914 | 311.7335 | 396.1121 | 537.5018 | 397.8887 | 549.2723 | -0.3377 | 0.6593 |
| Tb927.11.4790 | 112.9402 | 161.8158 | 125.3519 | 173.1624 | 144.4348 | 191.6897 | -0.3381 | 0.5002 |
| Tb927.7.190 | 109.6184 | 66.6301 | 145.4082 | 131.9857 | 115.7942 | 158.7492 | -0.3404 | 0.3453 |
| Tb927.10.800 | 773.9726 | 709.1342 | 636.7878 | 934.1944 | 910.9556 | 835.0208 | -0.3423 | 1.6111 |
| Tb927.11.11610 | 179.3756 | 69.0097 | 40.1126 | 97.4268 | 146.5906 | 117.0775 | -0.3431 | 0.2040 |
| Tb927.3.2500 | 199.3062 | 187.9919 | 243.1827 | 297.7951 | 220.5018 | 282.9705 | -0.3437 | 0.6378 |
| Tb927.11.1690 | 4231.9360 | 4797.3640 | 4392.3314 | 5662.8870 | 5825.1269 | 5561.3816 | -0.3440 | 3.9553 |
| Tb927.3.4720 | 36.5395 | 49.9725 | 40.1126 | 62.1326 | 53.2777 | 46.4341 | -0.3443 | 0.2815 |
| Tb927.1.1220 | 186.0192 | 249.8627 | 353.4924 | 329.7805 | 320.8978 | 357.9795 | -0.3447 | 0.5774 |
| Tb927.7.2060 | 99.6531 | 109.4637 | 62.6760 | 136.7652 | 106.5553 | 101.2026 | -0.3450 | 0.3738 |
| Tb927.11.1310 | 225.8804 | 168.9548 | 125.3519 | 184.1918 | 220.8097 | 250.8237 | -0.3453 | 0.4833 |
| Tb927.9.5960 | 26.5742 | 9.5186 | 35.0985 | 44.8531 | 21.2495 | 23.8124 | -0.3458 | 0.1431 |
| Tb927.5.1880 | 89.6878 | 116.6026 | 183.0138 | 151.8388 | 127.4968 | 218.6770 | -0.3458 | 0.3356 |
| Tb927.3.5590 | 581.3099 | 454.5122 | 463.8021 | 606.2521 | 655.3460 | 634.6000 | -0.3463 | 1.3015 |
| Tb927.10.15130 | 23.2524 | 57.1115 | 57.6619 | 64.7061 | 44.9626 | 69.0559 | -0.3475 | 0.2359 |
| Tb927.6.5060 | 122.9055 | 138.0194 | 105.2956 | 140.8093 | 168.1480 | 157.1617 | -0.3475 | 0.5687 |
| Tb927.10.4590 | 192.6627 | 102.3247 | 205.5772 | 200.7360 | 220.5018 | 212.3271 | -0.3478 | 0.4581 |
| Tb927.8.4960 | 23.2524 | 92.8061 | 5.0141 | 56.6178 | 39.7273 | 59.1341 | -0.3482 | 0.1163 |
| Tb927.10.10160 | 272.3852 | 142.7787 | 205.5772 | 230.8831 | 285.1741 | 267.4924 | -0.3487 | 0.5212 |
| Tb927.10.6090 | 46.5048 | 92.8061 | 12.5352 | 77.9414 | 54.8175 | 61.5153 | -0.3496 | 0.1623 |
| Tb927.10.3110 | 3.3218 | 38.0743 | 40.1126 | 37.8678 | 33.2600 | 35.3217 | -0.3505 | 0.1439 |
| Tb927.7.2520 | 119.5837 | 140.3990 | 243.1827 | 244.1185 | 207.8753 | 193.2772 | -0.3508 | 0.4311 |
| Tb927.10.14615 | 156.1232 | 185.6123 | 215.6053 | 238.9714 | 234.3601 | 242.4894 | -0.3520 | 0.7887 |
| Tb927.11.5170 | 63.1136 | 47.5929 | 57.6619 | 62.5002 | 74.8351 | 76.1996 | -0.3524 | 0.3556 |
| Tb927.10.4890 | 152.8015 | 99.9451 | 95.2675 | 156.6182 | 120.7216 | 162.7179 | -0.3530 | 0.4441 |
| Tb927.6.460 | 33.2177 | 26.1761 | 55.1548 | 38.6031 | 56.9732 | 51.1966 | -0.3545 | 0.2359 |
| Tb927.9.6910 | 36.5395 | 57.1115 | 82.7323 | 58.8237 | 106.8633 | 61.9122 | -0.3551 | 0.2483 |
| Tb927.2.1895 | 102.9749 | 130.8805 | 137.8871 | 206.2507 | 150.2861 | 121.4431 | -0.3558 | 0.4252 |
| Tb927.3.4140 | 3.3218 | 23.7964 | 12.5352 | 6.6177 | 15.7061 | 29.7655 | -0.3578 | 0.1000 |
| Tb927.8.6570 | 577.9881 | 623.4669 | 436.2247 | 595.9579 | 809.9436 | 692.1465 | -0.3585 | 0.8760 |
| Tb927.2.4870 | 372.0383 | 252.2424 | 200.5631 | 375.3689 | 342.4553 | 332.5796 | -0.3601 | 0.6263 |
| Tb927.7.4040 | 116.2620 | 173.7141 | 150.4223 | 171.6918 | 192.7851 | 205.9771 | -0.3610 | 0.6261 |
| Tb927.11.6030 | 156.1232 | 85.6672 | 152.9293 | 176.8388 | 185.3939 | 141.6837 | -0.3626 | 0.4527 |
| Tb927.5.4320 | 428.5084 | 195.1309 | 278.2813 | 366.5454 | 368.6321 | 416.3198 | -0.3632 | 0.5215 |
| Tb927.10.11460 | 3.3218 | 2.3796 | 7.5211 | 1.1029 | 4.9274 | 11.1124 | -0.3632 | 0.0657 |
| Tb927.6.690 | 83.0443 | 95.1858 | 105.2956 | 125.7357 | 111.1748 | 130.5712 | -0.3660 | 0.5414 |
| Tb927.5.3520 | 152.8015 | 176.0937 | 283.2953 | 227.2067 | 303.3439 | 262.3331 | -0.3665 | 0.5212 |
| Tb927.10.6480 | 112.9402 | 221.3070 | 250.7038 | 244.1185 | 259.6131 | 257.5706 | -0.3668 | 0.5012 |
| Tb927.10.2340 | 136.1926 | 126.1212 | 125.3519 | 144.8534 | 173.6913 | 180.1803 | -0.3668 | 0.6454 |
| Tb927.11.10210 | 49.8266 | 164.1955 | 35.0985 | 124.2651 | 90.8492 | 109.1401 | -0.3686 | 0.2046 |
| Tb927.11.14540 | 6.6435 | 4.7593 | 17.5493 | 13.6030 | 12.6265 | 11.5093 | -0.3695 | 0.1171 |
| Tb927.9.3370 | 245.8110 | 473.5493 | 265.7461 | 392.2808 | 440.6956 | 446.0853 | -0.3695 | 0.5748 |
| Tb927.7.6740 | 146.1579 | 123.7415 | 47.6337 | 127.9416 | 150.2861 | 128.9837 | -0.3697 | 0.3189 |
| Tb927.7.1780 | 56.4701 | 83.2876 | 100.2815 | 144.8534 | 89.0014 | 78.9777 | -0.3707 | 0.3222 |
| Tb927.7.2960 | 3.3218 | 21.4168 | 47.6337 | 31.2501 | 41.8830 | 22.2249 | -0.3713 | 0.1332 |
| Tb927.2.2670 | 69.7572 | 69.0097 | 120.3378 | 128.6769 | 110.5588 | 97.6308 | -0.3716 | 0.3996 |
| Tb927.9.15010 | 16.6089 | 19.0372 | 12.5352 | 31.2501 | 10.1628 | 21.0343 | -0.3719 | 0.1408 |
| Tb927.5.3010 | 106.2967 | 152.2973 | 167.9716 | 190.8095 | 173.6913 | 192.8803 | -0.3720 | 0.6441 |
| Tb927.9.7550 | 355.4295 | 216.5477 | 295.8305 | 383.4572 | 372.0197 | 359.5670 | -0.3721 | 0.8299 |
| Tb927.7.3300 | 710.8589 | 528.2812 | 506.4218 | 805.1498 | 789.3101 | 654.4436 | -0.3722 | 1.0648 |
| Tb927.10.9770 | 59.7919 | 109.4637 | 72.7041 | 110.2945 | 119.7977 | 86.1214 | -0.3722 | 0.3872 |
| Tb927.7.4645 | 76.4007 | 80.9079 | 117.8308 | 126.4710 | 116.7181 | 115.0932 | -0.3728 | 0.5025 |
| Tb927.8.2670 | 76.4007 | 85.6672 | 110.3097 | 122.0592 | 108.7111 | 124.2213 | -0.3730 | 0.5214 |
| Tb927.11.11270 | 29.8959 | 4.7593 | 10.0282 | 28.3089 | 24.9450 | 3.1750 | -0.3733 | 0.0935 |
| Tb927.11.7150 | 166.0885 | 290.3167 | 147.9153 | 283.8245 | 251.9140 | 251.2206 | -0.3734 | 0.5212 |
| Tb927.8.3460 | 56.4701 | 71.3893 | 27.5774 | 58.4561 | 70.5236 | 72.2309 | -0.3735 | 0.2875 |
| Tb927.10.3290 | 239.1675 | 183.2327 | 255.7179 | 278.3098 | 286.0980 | 311.5453 | -0.3736 | 0.8822 |
| Tb927.10.14260 | 36.5395 | 26.1761 | 97.7745 | 57.3531 | 58.8210 | 92.8683 | -0.3737 | 0.2061 |
| Tb927.8.8340 | 156.1232 | 126.1212 | 32.5915 | 153.3093 | 106.8633 | 145.2555 | -0.3737 | 0.2391 |
| Tb927.6.2810 | 166.0885 | 107.0840 | 97.7745 | 166.9123 | 171.2276 | 137.3181 | -0.3752 | 0.5130 |
| Tb927.4.4200 | 1411.7526 | 1696.6868 | 1777.4903 | 2115.0807 | 2188.6956 | 2053.8179 | -0.3765 | 2.4386 |
| Tb927.2.3930 | 23.2524 | 76.1486 | 27.5774 | 51.8384 | 64.9803 | 50.7997 | -0.3786 | 0.2200 |

| | | | | | | | | |
|---|---|---|---|---|---|---|---|---|
| Tb927.7.1500 | 129.5491 | 149.9176 | 245.6898 | 216.1772 | 254.0698 | 216.2958 | -0.3788 | 0.5424 |
| Tb927.10.15720 | 126.2273 | 45.2133 | 235.6616 | 151.4711 | 190.9373 | 186.9272 | -0.3795 | 0.2471 |
| Tb927.6.1740 | 73.0790 | 73.7690 | 37.6056 | 69.8532 | 74.5271 | 94.4558 | -0.3796 | 0.3403 |
| Tb927.1.2760 | 9.9653 | 40.4540 | 40.1126 | 51.1031 | 29.2565 | 40.0842 | -0.3800 | 0.1922 |
| Tb927.2.6200 | 19.9306 | 23.7964 | 7.5211 | 26.1030 | 22.4813 | 17.8593 | -0.3807 | 0.1649 |
| Tb927.7.4420 | 345.4642 | 221.3070 | 220.6194 | 302.5746 | 361.5490 | 352.8201 | -0.3813 | 0.7469 |
| Tb927.8.6110 | 63.1136 | 99.9451 | 97.7745 | 92.6474 | 142.5870 | 107.5526 | -0.3817 | 0.4148 |
| Tb927.1.840 | 53.1483 | 104.7044 | 55.1548 | 87.1327 | 85.6138 | 107.9495 | -0.3825 | 0.3586 |
| Tb927.10.9250 | 66.4354 | 69.0097 | 85.2393 | 77.9414 | 94.5448 | 116.2838 | -0.3828 | 0.4226 |
| Tb927.11.14840 | 56.4701 | 28.5557 | 20.0563 | 50.0002 | 30.4884 | 53.9747 | -0.3831 | 0.2149 |
| Tb927.2.5180 | 102.9749 | 45.2133 | 92.7604 | 110.6621 | 99.7801 | 100.4089 | -0.3834 | 0.3823 |
| Tb927.10.8210 | 69.7572 | 111.8433 | 175.4927 | 131.2504 | 152.7498 | 186.5303 | -0.3851 | 0.3866 |
| Tb927.10.8700 | 66.4354 | 59.4911 | 40.1126 | 58.0884 | 73.6032 | 83.7402 | -0.3855 | 0.3523 |
| Tb927.3.4380 | 700.8936 | 535.4201 | 629.2666 | 884.9295 | 819.1825 | 725.0870 | -0.3859 | 1.4238 |
| Tb927.4.140 | 29.8959 | 26.1761 | 40.1126 | 33.0883 | 47.1184 | 45.6404 | -0.3862 | 0.2681 |
| Tb927.10.10970 | 19.9306 | 28.5557 | 15.0422 | 26.4707 | 32.0282 | 25.0030 | -0.3881 | 0.2121 |
| Tb927.11.12480 | 455.0826 | 490.2068 | 305.8587 | 431.9868 | 583.8985 | 619.9157 | -0.3881 | 0.7415 |
| Tb927.2.5210 | 186.0192 | 187.9919 | 235.6616 | 283.4568 | 255.9175 | 260.7456 | -0.3881 | 0.9666 |
| Tb927.9.9200 | 129.5491 | 195.1309 | 228.1405 | 200.7360 | 282.4024 | 245.6644 | -0.3884 | 0.5901 |
| Tb927.10.14000 | 136.1926 | 226.0663 | 205.5772 | 229.7802 | 203.5638 | 315.9109 | -0.3894 | 0.5527 |
| Tb927.9.7820 | 239.1675 | 166.5751 | 273.2672 | 305.1481 | 256.8414 | 325.4359 | -0.3894 | 0.7143 |
| Tb927.5.1090 | 272.3852 | 295.0760 | 260.7320 | 375.0013 | 364.6286 | 346.4701 | -0.3898 | 1.3446 |
| Tb927.7.1380 | 99.6531 | 76.1486 | 75.2112 | 90.8091 | 111.7907 | 123.8244 | -0.3902 | 0.4909 |
| Tb927.8.7170 | 176.0539 | 192.7512 | 328.4220 | 343.7512 | 270.3918 | 304.0047 | -0.3908 | 0.5901 |
| Tb927.6.4680 | 1099.5061 | 832.8757 | 759.6326 | 1102.5773 | 1201.6730 | 1214.4314 | -0.3918 | 1.4408 |
| Tb927.11.14705 | 362.0730 | 704.3749 | 596.6751 | 716.9142 | 730.4891 | 745.7244 | -0.3919 | 0.7964 |
| Tb927.7.6180 | 106.2967 | 97.5654 | 218.1123 | 190.8095 | 202.9479 | 163.1148 | -0.3949 | 0.4251 |
| Tb927.7.4640 | 39.8612 | 26.1761 | 52.6478 | 65.4414 | 52.9697 | 37.3061 | -0.3958 | 0.2696 |
| Tb927.7.7300 | 129.5491 | 268.8999 | 65.1830 | 205.1478 | 202.3319 | 204.7865 | -0.3963 | 0.3038 |
| Tb927.4.2710 | 139.5144 | 66.6301 | 145.4082 | 148.1623 | 146.5906 | 165.0992 | -0.3972 | 0.4581 |
| Tb927.11.14060 | 401.9343 | 273.6592 | 205.5772 | 350.7365 | 394.1931 | 408.7792 | -0.3991 | 0.6931 |
| Tb927.10.6380 | 488.3003 | 414.0582 | 471.3232 | 601.4726 | 629.1691 | 577.0534 | -0.4006 | 1.8640 |
| Tb927.11.1890 | 783.9379 | 568.7351 | 496.3936 | 829.7822 | 784.6906 | 816.7647 | -0.4020 | 1.1887 |
| Tb927.11.16590 | 3.3218 | 19.0372 | 10.0282 | 6.9853 | 24.9450 | 11.9062 | -0.4023 | 0.1149 |
| Tb927.11.14495 | 43.1830 | 85.6672 | 157.9434 | 137.8681 | 123.8013 | 121.4431 | -0.4029 | 0.3252 |
| Tb927.10.14730 | 189.3409 | 185.6123 | 160.4505 | 230.5155 | 224.5053 | 252.0144 | -0.4039 | 0.9989 |
| Tb927.3.3760 | 29.8959 | 80.9079 | 87.7463 | 118.7504 | 69.5997 | 78.1840 | -0.4046 | 0.2938 |
| Tb927.7.1540 | 102.9749 | 42.8336 | 100.2815 | 95.9562 | 101.9359 | 125.0150 | -0.4047 | 0.3738 |
| Tb927.9.15070 | 345.4642 | 333.1503 | 290.8165 | 426.1044 | 464.4087 | 390.1262 | -0.4053 | 1.3553 |
| Tb927.9.6110 | 36.5395 | 2.3796 | 27.5774 | 24.6324 | 32.3362 | 29.3686 | -0.4066 | 0.1476 |
| Tb927.7.3470 | 106.2967 | 45.2133 | 77.7182 | 77.2061 | 135.8118 | 87.3121 | -0.4072 | 0.3329 |
| Tb927.5.2940 | 102.9749 | 95.1858 | 37.6056 | 106.6180 | 94.5448 | 109.5370 | -0.4083 | 0.3638 |
| Tb927.4.4630 | 448.4391 | 537.7997 | 609.2103 | 736.3996 | 678.4433 | 713.1808 | -0.4091 | 1.6993 |
| Tb927.11.11680 | 56.4701 | 52.3522 | 77.7182 | 63.2355 | 87.4616 | 97.6308 | -0.4094 | 0.3986 |
| Tb927.11.3330 | 199.3062 | 90.4265 | 280.7883 | 231.2508 | 250.0662 | 275.0330 | -0.4094 | 0.4088 |
| Tb927.11.3010 | 102.9749 | 21.4168 | 45.1267 | 76.8385 | 60.3608 | 83.7402 | -0.4097 | 0.2377 |
| Tb927.11.9450 | 26.5742 | 2.3796 | 20.0563 | 23.8971 | 19.4017 | 20.2405 | -0.4104 | 0.1463 |
| Tb927.5.2550 | 102.9749 | 54.7318 | 45.1267 | 60.6620 | 96.3925 | 108.7432 | -0.4106 | 0.3194 |
| Tb927.10.5000 | 6.6435 | 49.9725 | 17.5493 | 45.5884 | 27.1008 | 28.1780 | -0.4110 | 0.1640 |
| Tb927.11.14960 | 26.5742 | 61.8708 | 5.0141 | 34.1913 | 51.1219 | 39.6873 | -0.4111 | 0.1596 |
| Tb927.7.2300 | 46.5048 | 21.4168 | 20.0563 | 38.9707 | 30.1804 | 45.2435 | -0.4113 | 0.2428 |
| Tb927.11.11250 | 365.3948 | 276.0388 | 401.1262 | 404.7808 | 490.8936 | 487.7569 | -0.4113 | 1.0684 |
| Tb927.11.10020 | 528.1616 | 549.6980 | 591.6611 | 709.1936 | 696.3051 | 819.9397 | -0.4122 | 1.9362 |
| Tb927.7.1400 | 136.1926 | 116.6026 | 223.1264 | 190.8095 | 230.0486 | 214.3114 | -0.4132 | 0.5898 |
| Tb927.3.1085 | 29.8959 | 14.2779 | 40.1126 | 29.4119 | 38.8034 | 43.6560 | -0.4162 | 0.2397 |
| Tb927.9.5220 | 119.5837 | 157.0566 | 152.9293 | 137.5005 | 231.8964 | 206.3740 | -0.4163 | 0.5734 |
| Tb927.11.14360 | 255.7763 | 102.3247 | 225.6335 | 260.2950 | 309.5032 | 204.7865 | -0.4171 | 0.4530 |
| Tb927.5.3510 | 1498.1186 | 1658.6125 | 1647.1243 | 2285.6696 | 1966.6540 | 2172.0860 | -0.4172 | 3.3583 |
| Tb927.10.5310 | 59.7919 | 45.2133 | 117.8308 | 106.2504 | 89.0014 | 103.5839 | -0.4181 | 0.3650 |
| Tb927.10.8690 | 66.4354 | 30.9354 | 25.0704 | 56.9855 | 65.5962 | 37.7029 | -0.4189 | 0.2630 |
| Tb927.7.1570 | 16.6089 | 21.4168 | 17.5493 | 33.8236 | 24.9450 | 15.8749 | -0.4190 | 0.1995 |
| Tb927.10.9110 | 272.3852 | 242.7238 | 305.8587 | 367.2807 | 286.0980 | 444.8947 | -0.4196 | 0.8428 |
| Tb927.10.6640 | 79.7225 | 161.8158 | 77.7182 | 141.9122 | 138.8915 | 150.8117 | -0.4221 | 0.4738 |
| Tb927.8.4680 | 305.6029 | 318.8724 | 330.9291 | 463.9722 | 399.4285 | 419.0979 | -0.4223 | 1.5886 |
| Tb927.5.3660 | 73.0790 | 147.5380 | 95.2675 | 132.7210 | 147.5144 | 148.0336 | -0.4226 | 0.5450 |
| Tb927.10.12830 | 172.7321 | 176.0937 | 87.7463 | 184.1918 | 227.8929 | 171.4491 | -0.4243 | 0.5416 |
| Tb927.5.3560 | 142.8361 | 230.8255 | 155.4364 | 237.5008 | 257.1494 | 220.6614 | -0.4250 | 0.7895 |
| Tb927.3.2250 | 714.1807 | 625.8466 | 669.3793 | 888.9736 | 935.5927 | 866.3738 | -0.4254 | 2.8147 |
| Tb927.1.2780 | 59.7919 | 61.8708 | 30.0845 | 67.2796 | 79.4545 | 55.9591 | -0.4259 | 0.3579 |
| Tb927.7.1520 | 494.9438 | 380.7432 | 423.6895 | 559.1931 | 604.8400 | 573.8784 | -0.4274 | 1.8034 |
| Tb927.9.10000 | 132.8708 | 135.6398 | 125.3519 | 179.0447 | 197.0965 | 153.1930 | -0.4278 | 0.8183 |
| Tb927.4.4230 | 192.6627 | 147.5380 | 228.1405 | 286.3980 | 250.6822 | 226.2176 | -0.4280 | 0.8359 |
| Tb927.1.2750 | 9.9653 | 57.1115 | 107.8027 | 59.1914 | 75.1431 | 103.9807 | -0.4293 | 0.1997 |
| Tb927.7.6110 | 83.0443 | 45.2133 | 102.7886 | 98.8974 | 109.6350 | 101.5995 | -0.4319 | 0.4556 |

| | | | | | | | | |
|---|---|---|---|---|---|---|---|---|
| Tb927.7.5980 | 13.2871 | 14.2779 | 10.0282 | 8.8236 | 25.8689 | 15.8749 | -0.4325 | 0.1555 |
| Tb927.10.12970 | 298.9594 | 314.1131 | 335.9432 | 433.0897 | 437.3080 | 413.1448 | -0.4327 | 1.8363 |
| Tb927.5.4090 | 1993.0625 | 1670.5107 | 1707.2932 | 2350.3757 | 2502.2023 | 2382.4287 | -0.4332 | 3.8341 |
| Tb927.11.1020 | 169.4103 | 197.5105 | 203.0701 | 247.7950 | 267.9281 | 257.5706 | -0.4334 | 1.2177 |
| Tb927.11.1390 | 315.5682 | 368.8450 | 223.1264 | 402.9426 | 400.6603 | 422.6698 | -0.4344 | 1.0557 |
| Tb927.1.70 | 6.6435 | 4.7593 | 7.5211 | 10.6618 | 10.7787 | 3.9687 | -0.4345 | 0.1135 |
| Tb927.10.1050 | 89.6878 | 40.4540 | 77.7182 | 97.7945 | 100.0881 | 79.7715 | -0.4355 | 0.4318 |
| Tb927.10.10390 | 355.4295 | 368.8450 | 551.5485 | 554.7813 | 630.0930 | 545.3035 | -0.4357 | 1.1172 |
| Tb927.4.2120 | 6.6435 | 2.3796 | 10.0282 | 4.4118 | 14.7822 | 6.3500 | -0.4364 | 0.1050 |
| Tb927.11.17010 | 96.3314 | 66.6301 | 30.0845 | 83.4562 | 97.3164 | 76.9934 | -0.4369 | 0.3517 |
| Tb927.7.4270 | 96.3314 | 128.5008 | 195.5490 | 222.7949 | 158.9091 | 191.6897 | -0.4370 | 0.5718 |
| Tb927.4.610 | 96.3314 | 107.0840 | 52.6478 | 111.7651 | 127.1889 | 106.7588 | -0.4375 | 0.5100 |
| Tb927.6.1250 | 36.5395 | 14.2779 | 40.1126 | 37.5001 | 42.1910 | 42.0685 | -0.4377 | 0.2787 |
| Tb927.10.5720 | 46.5048 | 28.5557 | 132.8730 | 112.1327 | 102.2438 | 68.2622 | -0.4378 | 0.2513 |
| Tb927.3.180 | 3.3218 | 7.1389 | 17.5493 | 15.8089 | 16.9380 | 5.9531 | -0.4386 | 0.1244 |
| Tb927.11.7740 | 13.2871 | 11.8982 | 2.5070 | 13.9706 | 12.6265 | 10.3187 | -0.4390 | 0.1404 |
| Tb927.11.12580 | 73.0790 | 85.6672 | 82.7323 | 111.7651 | 107.4792 | 109.9338 | -0.4400 | 0.6921 |
| Tb927.1.3400 | 212.5933 | 521.1422 | 172.9857 | 434.1927 | 385.2622 | 415.1292 | -0.4401 | 0.4438 |
| Tb927.11.3300 | 262.4199 | 218.9273 | 255.7179 | 324.2658 | 350.1543 | 322.2609 | -0.4407 | 1.4629 |
| Tb927.10.13650 | 172.7321 | 116.6026 | 120.3378 | 216.1772 | 200.4841 | 134.9368 | -0.4407 | 0.6013 |
| Tb927.6.5050 | 169.4103 | 168.9548 | 230.6475 | 283.0892 | 242.0592 | 249.6331 | -0.4408 | 1.0059 |
| Tb927.8.1040 | 129.5491 | 47.5929 | 47.6337 | 123.5298 | 78.5307 | 98.0276 | -0.4410 | 0.3278 |
| Tb927.6.3110 | 388.6472 | 211.7884 | 368.5347 | 527.5753 | 399.7364 | 382.9825 | -0.4412 | 0.7484 |
| Tb927.7.6890 | 53.1483 | 116.6026 | 32.5915 | 102.2062 | 82.8421 | 92.4714 | -0.4449 | 0.3225 |
| Tb927.11.10740 | 179.3756 | 149.9176 | 185.5208 | 223.1625 | 247.6025 | 228.2020 | -0.4456 | 1.1302 |
| Tb927.9.11030 | 222.5586 | 140.3990 | 220.6194 | 248.5303 | 222.3495 | 321.4671 | -0.4471 | 0.7411 |
| Tb927.11.14850 | 1415.0743 | 1282.6286 | 1504.2231 | 1797.0650 | 2049.8041 | 1878.4000 | -0.4472 | 3.5012 |
| Tb927.10.11750 | 986.5659 | 832.8757 | 671.8863 | 1220.5924 | 1046.7674 | 1123.9444 | -0.4492 | 1.7398 |
| Tb927.9.9080 | 219.2369 | 152.2973 | 147.9153 | 280.8833 | 203.5638 | 219.8677 | -0.4505 | 0.7931 |
| Tb927.7.3570 | 3.3218 | 16.6575 | 25.0704 | 41.5443 | 10.1628 | 11.1124 | -0.4512 | 0.1318 |
| Tb927.4.1260 | 46.5048 | 42.8336 | 25.0704 | 33.4560 | 84.3820 | 37.7029 | -0.4529 | 0.2572 |
| Tb927.8.6170 | 375.3601 | 433.0954 | 671.8863 | 610.6638 | 680.5990 | 742.1525 | -0.4535 | 0.9908 |
| Tb927.7.7040 | 119.5837 | 209.4087 | 110.3097 | 158.8241 | 263.3087 | 182.5616 | -0.4544 | 0.5245 |
| Tb927.10.2580 | 136.1926 | 176.0937 | 150.4223 | 187.8683 | 230.3566 | 219.0739 | -0.4545 | 0.9865 |
| Tb927.4.2110 | 132.8708 | 107.0840 | 92.7604 | 148.8976 | 144.1269 | 159.5430 | -0.4556 | 0.8285 |
| Tb927.11.1070 | 803.8685 | 1101.7756 | 1085.5476 | 1331.6222 | 1321.4708 | 1465.2552 | -0.4562 | 2.1531 |
| Tb927.8.7960 | 677.6412 | 563.9758 | 546.5344 | 822.7969 | 780.0712 | 840.5770 | -0.4566 | 2.5529 |
| Tb927.3.1110 | 76.4007 | 40.4540 | 72.7041 | 67.6473 | 97.6244 | 92.4714 | -0.4569 | 0.4462 |
| Tb927.10.11200 | 19.9306 | 23.7964 | 40.1126 | 33.8236 | 41.2671 | 41.2748 | -0.4576 | 0.3116 |
| Tb927.11.10690 | 102.9749 | 90.4265 | 122.8449 | 148.1623 | 155.2135 | 130.9681 | -0.4586 | 0.7963 |
| Tb927.6.3980 | 259.0981 | 349.8078 | 338.4502 | 418.0161 | 445.6230 | 447.2759 | -0.4590 | 1.6474 |
| Tb927.11.12970 | 66.4354 | 64.2504 | 60.1689 | 88.6032 | 108.0951 | 65.0872 | -0.4597 | 0.4892 |
| Tb927.9.6440 | 195.9845 | 380.7432 | 220.6194 | 386.0307 | 341.2234 | 376.6325 | -0.4603 | 0.7931 |
| Tb927.10.4510 | 1102.8279 | 987.5526 | 942.6465 | 1399.2695 | 1471.7569 | 1295.7904 | -0.4618 | 3.4336 |
| Tb927.11.4540 | 73.0790 | 47.5929 | 107.8027 | 103.6768 | 74.2192 | 136.9212 | -0.4622 | 0.3994 |
| Tb927.10.10510 | 3.3218 | 2.3796 | 2.5070 | 2.5735 | 3.0796 | 5.5562 | -0.4635 | 0.0852 |
| Tb927.11.16915 | 232.5240 | 64.2504 | 42.6197 | 146.3240 | 164.7604 | 151.2086 | -0.4636 | 0.2785 |
| Tb927.10.16120 | 215.9151 | 168.9548 | 243.1827 | 250.0009 | 267.9281 | 347.6608 | -0.4648 | 0.9321 |
| Tb927.4.1300 | 99.6531 | 266.5202 | 62.6760 | 187.8683 | 208.7992 | 198.4365 | -0.4654 | 0.3481 |
| Tb927.9.10080 | 212.5933 | 138.0194 | 122.8449 | 219.8537 | 171.5356 | 257.1737 | -0.4662 | 0.6828 |
| Tb927.11.5620 | 79.7225 | 95.1858 | 55.1548 | 126.1034 | 94.2368 | 98.0276 | -0.4682 | 0.5611 |
| Tb927.10.7560 | 43.1830 | 21.4168 | 7.5211 | 43.7501 | 32.3362 | 21.4311 | -0.4694 | 0.2049 |
| Tb927.8.2570 | 195.9845 | 69.0097 | 172.9857 | 201.1036 | 166.3002 | 234.9488 | -0.4698 | 0.4784 |
| Tb927.10.1940 | 9.9653 | 26.1761 | 40.1126 | 34.9266 | 38.4954 | 34.5280 | -0.4699 | 0.2729 |
| Tb927.3.3040 | 863.6604 | 1044.6641 | 1160.7588 | 1405.1519 | 1469.6011 | 1389.0556 | -0.4699 | 2.8234 |
| Tb927.10.1710 | 518.1962 | 544.9387 | 586.6470 | 734.5613 | 769.6004 | 786.2054 | -0.4703 | 3.1301 |
| Tb927.8.6120 | 465.0479 | 280.7981 | 313.3798 | 481.9869 | 526.0014 | 448.4665 | -0.4703 | 1.1456 |
| Tb927.5.480 | 106.2967 | 135.6398 | 90.2534 | 172.0594 | 128.4207 | 161.5273 | -0.4712 | 0.7332 |
| Tb927.5.2010 | 3614.0866 | 3581.3655 | 3602.6142 | 5095.6056 | 5050.9070 | 4826.7696 | -0.4718 | 10.0690 |
| Tb927.3.1120 | 558.0575 | 556.8369 | 686.9285 | 783.4586 | 901.7167 | 817.1615 | -0.4719 | 2.3412 |
| Tb927.2.5860 | 793.9032 | 820.9775 | 691.9426 | 1046.3271 | 1025.5180 | 1127.5162 | -0.4725 | 3.2547 |
| Tb927.10.6520 | 73.0790 | 57.1115 | 117.8308 | 113.2357 | 100.3961 | 131.7618 | -0.4744 | 0.5345 |
| Tb927.6.670 | 142.8361 | 116.6026 | 82.7323 | 166.5447 | 164.1445 | 140.8899 | -0.4757 | 0.7668 |
| Tb927.11.16370 | 172.7321 | 204.6495 | 280.7883 | 298.5304 | 319.3580 | 304.0047 | -0.4776 | 1.1414 |
| Tb927.10.4290 | 182.6974 | 366.4653 | 250.7038 | 318.3834 | 397.8887 | 405.2073 | -0.4778 | 0.8298 |
| Tb927.1.4700 | 3.3218 | 97.5654 | 25.0704 | 73.5297 | 43.7308 | 60.7216 | -0.4780 | 0.1689 |
| Tb927.7.5950 | 23.2524 | 35.6947 | 72.7041 | 62.8679 | 38.1875 | 84.5340 | -0.4786 | 0.2877 |
| Tb927.7.2770 | 325.5335 | 304.5945 | 280.7883 | 437.8691 | 447.4708 | 380.6012 | -0.4790 | 1.8117 |
| Tb927.2.2990 | 59.7919 | 73.7690 | 25.0704 | 68.7502 | 67.1360 | 84.9308 | -0.4793 | 0.3864 |
| Tb927.7.6250 | 182.6974 | 406.9193 | 185.5208 | 304.4128 | 417.2903 | 364.7263 | -0.4802 | 0.6061 |
| Tb927.9.13070 | 312.2465 | 259.3813 | 243.1827 | 347.7953 | 388.3418 | 394.4918 | -0.4808 | 1.6497 |
| Tb927.4.4310 | 544.7704 | 518.7626 | 639.2948 | 877.9442 | 653.4982 | 850.4989 | -0.4831 | 1.7133 |
| Tb927.10.8370 | 6.6435 | 47.5929 | 75.2112 | 67.2796 | 60.3608 | 56.3560 | -0.4833 | 0.2420 |
| Tb927.4.3410 | 49.8266 | 42.8336 | 80.2252 | 71.6914 | 94.2368 | 76.5965 | -0.4845 | 0.4914 |

| | | | | | | | | |
|---|---|---|---|---|---|---|---|---|
| Tb927.11.8060 | 56.4701 | 59.4911 | 67.6900 | 91.5444 | 76.6829 | 89.6933 | -0.4845 | 0.6300 |
| Tb927.10.12260 | 538.1269 | 604.4298 | 584.1400 | 828.6793 | 801.3207 | 793.3492 | -0.4850 | 3.5848 |
| Tb927.8.6540 | 159.4450 | 228.4459 | 223.1264 | 306.9863 | 316.5863 | 237.3301 | -0.4855 | 1.0429 |
| Tb927.6.3530 | 86.3660 | 159.4362 | 57.6619 | 119.1181 | 152.7498 | 155.5742 | -0.4867 | 0.4762 |
| Tb927.9.14200 | 79.7225 | 197.5105 | 47.6337 | 169.8535 | 111.4827 | 176.6085 | -0.4872 | 0.3444 |
| Tb927.11.10000 | 49.8266 | 185.6123 | 57.6619 | 125.0004 | 146.8985 | 143.2712 | -0.4886 | 0.3517 |
| Tb927.7.3930 | 102.9749 | 42.8336 | 25.0704 | 77.2061 | 86.8457 | 71.0403 | -0.4893 | 0.3329 |
| Tb927.10.5040 | 93.0096 | 118.9822 | 157.9434 | 153.3093 | 188.4736 | 181.7678 | -0.4898 | 0.8294 |
| Tb927.2.3720 | 156.1232 | 116.6026 | 67.6900 | 150.7358 | 153.9817 | 168.6710 | -0.4905 | 0.6446 |
| Tb927.11.15820 | 79.7225 | 107.0840 | 87.7463 | 123.8975 | 118.8739 | 145.6524 | -0.4905 | 0.7998 |
| Tb927.10.14240 | 770.6508 | 590.1519 | 754.6186 | 947.0621 | 1020.5906 | 996.1513 | -0.4908 | 2.6866 |
| Tb927.10.8150 | 176.0539 | 121.3619 | 170.4786 | 233.0890 | 232.8203 | 187.7209 | -0.4909 | 0.9872 |
| Tb927.8.2520 | 335.4988 | 311.7335 | 376.0558 | 477.5752 | 470.5680 | 490.1382 | -0.4909 | 2.3274 |
| Tb927.11.1270 | 26.5742 | 7.1389 | 15.0422 | 9.1912 | 19.0937 | 38.8936 | -0.4913 | 0.1689 |
| Tb927.11.9520 | 116.2620 | 202.2698 | 130.3660 | 260.6627 | 199.8682 | 175.4179 | -0.4927 | 0.7249 |
| Tb927.10.12000 | 19.9306 | 64.2504 | 22.5633 | 50.3678 | 49.8901 | 52.7841 | -0.4945 | 0.3122 |
| Tb927.7.5770 | 96.3314 | 97.5654 | 127.8590 | 156.9858 | 152.1339 | 146.0493 | -0.4954 | 0.9627 |
| Tb927.10.1980 | 169.4103 | 140.3990 | 125.3519 | 204.4125 | 171.5356 | 234.5520 | -0.4960 | 0.9666 |
| Tb927.8.7230 | 13.2871 | 38.0743 | 40.1126 | 52.5737 | 38.4954 | 40.8779 | -0.4967 | 0.3301 |
| Tb927.11.6380 | 288.9941 | 185.6123 | 245.6898 | 293.0157 | 349.2304 | 367.5044 | -0.4970 | 1.1878 |
| Tb927.3.5070 | 43.1830 | 61.8708 | 17.5493 | 64.3385 | 50.1980 | 58.7372 | -0.4971 | 0.3467 |
| Tb927.3.1740 | 508.2309 | 514.0033 | 343.4643 | 662.8699 | 671.3601 | 590.1502 | -0.4978 | 1.6075 |
| Tb927.11.13340 | 9.9653 | 57.1115 | 45.1267 | 55.1472 | 66.8280 | 39.6873 | -0.4983 | 0.2805 |
| Tb927.6.4310 | 49.8266 | 99.9451 | 27.5774 | 101.1033 | 50.1980 | 100.8057 | -0.4988 | 0.3139 |
| Tb927.5.1280 | 391.9690 | 335.5299 | 348.4783 | 534.9283 | 567.8844 | 413.5417 | -0.4993 | 1.5710 |
| Tb927.9.9115 | 245.8110 | 261.7609 | 366.0276 | 343.7512 | 443.7752 | 451.2446 | -0.4994 | 1.1866 |
| Tb927.11.4130 | 634.4582 | 909.0243 | 862.4212 | 1076.4743 | 1280.8196 | 1062.8259 | -0.5025 | 1.9934 |
| Tb927.11.16070 | 298.9594 | 226.0663 | 152.9293 | 357.7218 | 313.8147 | 282.1767 | -0.5026 | 0.9166 |
| Tb927.10.12290 | 146.1579 | 116.6026 | 172.9857 | 188.2359 | 212.8027 | 215.8989 | -0.5039 | 1.0825 |
| Tb927.3.5440 | 69.7572 | 121.3619 | 160.4505 | 177.5741 | 190.3214 | 135.7306 | -0.5046 | 0.6292 |
| Tb927.8.4620 | 112.9402 | 187.9919 | 170.4786 | 191.9124 | 252.5300 | 230.5832 | -0.5050 | 0.9367 |
| Tb927.7.5400 | 13.2871 | 2.3796 | 22.5633 | 20.5883 | 19.4017 | 13.8906 | -0.5052 | 0.1767 |
| Tb927.9.7910 | 9.9653 | 11.8982 | 5.0141 | 16.9118 | 12.0106 | 9.1281 | -0.5053 | 0.1733 |
| Tb927.10.3360 | 102.9749 | 54.7318 | 35.0985 | 97.7945 | 75.4510 | 96.0433 | -0.5066 | 0.4401 |
| Tb927.10.8350 | 166.0885 | 168.9548 | 157.9434 | 247.7950 | 230.0486 | 222.6458 | -0.5072 | 1.4759 |
| Tb927.2.4130 | 53.1483 | 66.6301 | 55.1548 | 69.1179 | 121.9535 | 58.3403 | -0.5089 | 0.4377 |
| Tb927.9.11870 | 66.4354 | 138.0194 | 75.2112 | 136.0299 | 139.5074 | 126.9994 | -0.5097 | 0.6425 |
| Tb927.11.15030 | 308.9247 | 204.6495 | 235.6616 | 361.0306 | 407.4355 | 292.4954 | -0.5120 | 1.1559 |
| Tb927.3.4620 | 69.7572 | 71.3893 | 40.1126 | 77.9414 | 86.2297 | 93.2652 | -0.5128 | 0.5943 |
| Tb927.6.4630 | 119.5837 | 107.0840 | 37.6056 | 115.0739 | 133.0402 | 126.2056 | -0.5129 | 0.4803 |
| Tb927.5.2570 | 142.8361 | 99.9451 | 42.6197 | 87.1327 | 209.1071 | 107.9495 | -0.5134 | 0.3582 |
| Tb927.7.6190 | 39.8612 | 23.7964 | 27.5774 | 39.7060 | 32.9521 | 55.9591 | -0.5134 | 0.3596 |
| Tb927.3.3100 | 49.8266 | 16.6575 | 42.6197 | 40.0737 | 35.4158 | 78.5809 | -0.5142 | 0.2925 |
| Tb927.8.6710 | 9.9653 | 2.3796 | 10.0282 | 6.9853 | 10.4708 | 13.8906 | -0.5142 | 0.1504 |
| Tb927.2.2230 | 59.7919 | 99.9451 | 90.2534 | 115.8092 | 147.5144 | 97.6308 | -0.5162 | 0.6519 |
| Tb927.10.1330 | 43.1830 | 14.2779 | 5.0141 | 28.6766 | 23.4052 | 34.5280 | -0.5169 | 0.2096 |
| Tb927.11.6280 | 172.7321 | 264.1406 | 228.1405 | 330.8835 | 302.1121 | 327.8171 | -0.5185 | 1.4720 |
| Tb927.11.7140 | 23.2524 | 45.2133 | 55.1548 | 71.3238 | 41.5751 | 67.0715 | -0.5194 | 0.3920 |
| Tb927.9.3440 | 182.6974 | 361.7060 | 280.7883 | 348.1630 | 430.2248 | 413.9386 | -0.5204 | 1.0269 |
| Tb927.10.7310 | 19.9306 | 23.7964 | 57.6619 | 47.4266 | 64.3643 | 35.3217 | -0.5232 | 0.3184 |
| Tb927.9.12320 | 26.5742 | 2.3796 | 17.5493 | 25.7354 | 14.7822 | 24.6061 | -0.5239 | 0.1912 |
| Tb927.10.7590 | 39.8612 | 109.4637 | 15.0422 | 84.5591 | 69.5997 | 84.1371 | -0.5251 | 0.2817 |
| Tb927.1.1840 | 401.9343 | 587.7723 | 481.3514 | 715.0760 | 740.3439 | 672.6998 | -0.5254 | 2.1983 |
| Tb927.8.2820 | 23.2524 | 45.2133 | 35.0985 | 51.4708 | 70.2156 | 28.9717 | -0.5260 | 0.3349 |
| Tb927.4.690 | 129.5491 | 104.7044 | 45.1267 | 144.4858 | 129.6526 | 125.0150 | -0.5280 | 0.5627 |
| Tb927.11.3720 | 322.2118 | 237.9645 | 288.3094 | 388.6043 | 400.9683 | 427.4322 | -0.5287 | 1.9886 |
| Tb927.3.3680 | 83.0443 | 154.6769 | 95.2675 | 134.5593 | 194.3249 | 155.5742 | -0.5290 | 0.7140 |
| Tb927.9.9840 | 49.8266 | 57.1115 | 42.6197 | 83.4562 | 82.8421 | 49.6091 | -0.5296 | 0.5001 |
| Tb927.8.1990 | 132.8708 | 76.1486 | 37.6056 | 94.4856 | 114.8703 | 142.0805 | -0.5296 | 0.4428 |
| Tb927.11.4630 | 156.1232 | 121.3619 | 333.4361 | 282.3539 | 295.6448 | 305.9891 | -0.5297 | 0.6290 |
| Tb927.10.3580 | 109.6184 | 126.1212 | 125.3519 | 206.2507 | 177.6949 | 139.3024 | -0.5308 | 0.9471 |
| Tb927.1.2640 | 225.8804 | 152.2973 | 263.2390 | 352.2071 | 327.0571 | 246.0613 | -0.5324 | 0.9841 |
| Tb927.3.1290 | 93.0096 | 45.2133 | 115.3238 | 139.3387 | 111.4827 | 114.2994 | -0.5331 | 0.5785 |
| Tb927.10.15970 | 46.5048 | 76.1486 | 37.6056 | 63.6032 | 81.6103 | 88.5027 | -0.5340 | 0.5215 |
| Tb927.9.10890 | 943.3829 | 837.6350 | 674.3933 | 1228.3130 | 1145.9316 | 1171.9660 | -0.5346 | 2.9921 |
| Tb927.10.11630 | 73.0790 | 30.9354 | 27.5774 | 66.1767 | 47.4264 | 73.0246 | -0.5347 | 0.3905 |
| Tb927.8.2700 | 6.6435 | 38.0743 | 5.0141 | 22.7942 | 30.1804 | 20.6374 | -0.5347 | 0.1897 |
| Tb927.2.4560 | 66.4354 | 49.9725 | 45.1267 | 85.6621 | 90.5412 | 55.5622 | -0.5349 | 0.5348 |
| Tb927.11.13090 | 29.8959 | 23.7964 | 12.5352 | 33.8236 | 34.1839 | 26.5905 | -0.5363 | 0.3311 |
| Tb927.1.2210 | 6.6435 | 59.4911 | 25.0704 | 36.7648 | 71.7555 | 26.1936 | -0.5378 | 0.2213 |
| Tb927.5.2670 | 43.1830 | 49.9725 | 85.2393 | 67.6473 | 94.2368 | 99.2183 | -0.5380 | 0.5409 |
| Tb927.4.3470 | 162.7668 | 226.0663 | 92.7604 | 236.3979 | 233.1283 | 231.3770 | -0.5397 | 0.7785 |
| Tb927.11.8270 | 405.2560 | 249.8627 | 358.5065 | 451.8398 | 529.3890 | 485.7726 | -0.5418 | 1.5709 |
| Tb927.2.2130 | 481.6568 | 585.3926 | 463.8021 | 762.8703 | 676.5955 | 795.3335 | -0.5423 | 2.6948 |

| | | | | | | | | |
|---|---|---|---|---|---|---|---|---|
| Tb927.9.11000 | 23.2524 | 19.0372 | 37.6056 | 35.6619 | 39.4193 | 41.6717 | -0.5425 | 0.3933 |
| Tb927.5.4070 | 19.9306 | 11.8982 | 32.5915 | 44.4854 | 22.4813 | 26.9874 | -0.5439 | 0.2820 |
| Tb927.6.2130 | 59.7919 | 97.5654 | 112.8167 | 131.2504 | 136.1198 | 131.7618 | -0.5444 | 0.8589 |
| Tb927.8.2120 | 49.8266 | 78.5283 | 65.1830 | 104.4121 | 99.7801 | 80.9621 | -0.5444 | 0.7108 |
| Tb927.11.2640 | 9.9653 | 26.1761 | 75.2112 | 52.9414 | 47.7343 | 64.2934 | -0.5454 | 0.2799 |
| Tb927.10.13740 | 425.1867 | 316.4928 | 456.2810 | 557.3548 | 636.5603 | 550.0660 | -0.5457 | 1.9960 |
| Tb927.8.7000 | 53.1483 | 33.3150 | 50.1408 | 58.0884 | 80.3784 | 59.1341 | -0.5463 | 0.5373 |
| Tb927.10.4540 | 29.8959 | 30.9354 | 60.1689 | 58.8237 | 42.4989 | 76.9934 | -0.5478 | 0.4128 |
| Tb927.6.120 | 26.5742 | 23.7964 | 112.8167 | 81.9856 | 89.6173 | 68.6590 | -0.5478 | 0.3089 |
| Tb927.10.430 | 29.8959 | 26.1761 | 37.6056 | 47.0590 | 42.8069 | 47.2279 | -0.5480 | 0.4806 |
| Tb927.10.13120 | 36.5395 | 54.7318 | 30.0845 | 67.2796 | 49.8901 | 61.5153 | -0.5481 | 0.5028 |
| Tb927.4.1560 | 16.6089 | 2.3796 | 2.5070 | 5.1471 | 16.3221 | 8.3343 | -0.5482 | 0.1327 |
| Tb927.3.4520 | 827.1209 | 635.3652 | 376.0558 | 854.0470 | 868.1487 | 960.0358 | -0.5495 | 1.1399 |
| Tb927.5.1000 | 83.0443 | 71.3893 | 52.6478 | 100.3680 | 101.3199 | 98.8214 | -0.5496 | 0.8126 |
| Tb927.9.13110 | 239.1675 | 166.5751 | 188.0279 | 252.9420 | 338.7597 | 271.0643 | -0.5497 | 1.2878 |
| Tb927.10.200 | 9.9653 | 64.2504 | 40.1126 | 81.6179 | 39.4193 | 49.6091 | -0.5506 | 0.2908 |
| Tb927.3.1130 | 29.8959 | 61.8708 | 65.1830 | 60.2943 | 107.1712 | 65.4840 | -0.5518 | 0.4613 |
| Tb927.11.1540 | 26.5742 | 28.5557 | 57.6619 | 59.9267 | 73.9112 | 32.5436 | -0.5521 | 0.3572 |
| Tb927.11.20730 | 102.9749 | 138.0194 | 167.9716 | 215.8096 | 187.2417 | 202.0084 | -0.5521 | 1.1756 |
| Tb927.7.3060 | 245.8110 | 297.4556 | 313.3798 | 411.7661 | 393.2692 | 459.1821 | -0.5537 | 2.1824 |
| Tb927.10.4400 | 23.2524 | 45.2133 | 100.2815 | 71.3238 | 98.5483 | 80.9621 | -0.5543 | 0.3941 |
| Tb927.9.1120 | 312.2465 | 411.6786 | 325.9150 | 560.2960 | 477.6512 | 511.5693 | -0.5554 | 2.2460 |
| Tb927.10.11240 | 119.5837 | 109.4637 | 132.8730 | 175.0006 | 176.1550 | 180.5772 | -0.5555 | 1.3720 |
| Tb927.9.7650 | 29.8959 | 35.6947 | 12.5352 | 26.8383 | 48.3502 | 39.2904 | -0.5564 | 0.3311 |
| Tb927.2.3620 | 119.5837 | 54.7318 | 97.7745 | 123.8975 | 136.4278 | 134.9368 | -0.5569 | 0.7598 |
| Tb927.10.14140 | 139.5144 | 164.1955 | 388.5910 | 296.6922 | 346.4588 | 379.8075 | -0.5574 | 0.6429 |
| Tb927.5.860 | 66.4354 | 76.1486 | 52.6478 | 119.4857 | 83.1501 | 84.9308 | -0.5579 | 0.6828 |
| Tb927.11.7045 | 89.6878 | 59.4911 | 160.4505 | 152.2064 | 157.3693 | 146.8430 | -0.5579 | 0.6375 |
| Tb927.10.10410 | 26.5742 | 90.4265 | 75.2112 | 87.1327 | 129.6526 | 70.2465 | -0.5587 | 0.4318 |
| Tb927.9.15050 | 116.2620 | 164.1955 | 100.2815 | 209.9272 | 164.7604 | 188.9116 | -0.5591 | 1.0150 |
| Tb927.11.605 | 242.4893 | 178.4734 | 165.4645 | 282.3539 | 270.0839 | 304.4016 | -0.5597 | 1.5709 |
| Tb927.9.10710 | 86.3660 | 104.7044 | 67.6900 | 148.8976 | 111.4827 | 121.8400 | -0.5604 | 0.8501 |
| Tb927.3.3990 | 86.3660 | 11.8982 | 37.6056 | 56.2502 | 66.2121 | 73.8184 | -0.5611 | 0.3089 |
| Tb927.6.4780 | 548.0922 | 578.2537 | 867.4353 | 934.5620 | 1083.1071 | 932.2547 | -0.5622 | 1.8492 |
| Tb927.9.2120 | 372.0383 | 395.0210 | 323.4080 | 521.3253 | 528.1572 | 560.3847 | -0.5623 | 3.0330 |
| Tb927.7.5100 | 93.0096 | 95.1858 | 117.8308 | 137.8681 | 130.2685 | 185.3397 | -0.5625 | 0.9345 |
| Tb927.8.2970 | 96.3314 | 66.6301 | 270.7602 | 249.2656 | 194.9408 | 199.6271 | -0.5658 | 0.4581 |
| Tb927.5.730 | 93.0096 | 116.6026 | 115.3238 | 136.3975 | 196.4806 | 150.8117 | -0.5671 | 0.9876 |
| Tb927.3.3400 | 109.6184 | 118.9822 | 97.7745 | 153.3093 | 165.9922 | 165.4960 | -0.5703 | 1.3069 |
| Tb927.8.6550 | 89.6878 | 47.5929 | 30.0845 | 73.8973 | 95.4686 | 74.6121 | -0.5715 | 0.5012 |
| Tb927.1.3230 | 106.2967 | 121.3619 | 37.6056 | 138.2358 | 121.6455 | 133.3493 | -0.5723 | 0.5654 |
| Tb927.10.8115 | 53.1483 | 35.6947 | 70.1971 | 98.5297 | 73.6032 | 64.2934 | -0.5751 | 0.5719 |
| Tb927.8.2860 | 93.0096 | 21.4168 | 47.6337 | 71.6914 | 109.9429 | 55.5622 | -0.5754 | 0.3679 |
| Tb927.3.650 | 26.5742 | 16.6575 | 52.6478 | 49.2649 | 39.7273 | 54.3716 | -0.5754 | 0.3888 |
| Tb927.8.3270 | 19.9306 | 16.6575 | 25.0704 | 37.5001 | 31.7202 | 22.6218 | -0.5760 | 0.3563 |
| Tb927.3.2000 | 86.3660 | 69.0097 | 65.1830 | 128.3093 | 91.1572 | 107.1557 | -0.5763 | 0.8305 |
| Tb927.11.13160 | 9.9653 | 14.2779 | 7.5211 | 27.5736 | 10.1628 | 9.9218 | -0.5780 | 0.2018 |
| Tb927.10.5980 | 112.9402 | 90.4265 | 45.1267 | 97.4268 | 141.9711 | 128.1900 | -0.5787 | 0.6340 |
| Tb927.7.3040 | 149.4797 | 78.5283 | 122.8449 | 176.4712 | 208.1832 | 134.5400 | -0.5790 | 0.8198 |
| Tb927.3.2550 | 13.2871 | 9.5186 | 17.5493 | 25.7354 | 22.4813 | 11.9062 | -0.5792 | 0.2566 |
| Tb927.10.9830 | 43.1830 | 59.4911 | 60.1689 | 68.3826 | 85.9218 | 91.6777 | -0.5818 | 0.7177 |
| Tb927.6.4140 | 109.6184 | 59.4911 | 50.1408 | 103.6768 | 117.0261 | 101.5995 | -0.5818 | 0.7024 |
| Tb927.7.7140 | 508.2309 | 694.8563 | 498.9007 | 801.1057 | 860.7576 | 893.7580 | -0.5820 | 2.6955 |
| Tb927.9.6410 | 33.2177 | 76.1486 | 35.0985 | 77.9414 | 75.4510 | 65.8809 | -0.5823 | 0.5381 |
| Tb927.11.4330 | 23.2524 | 26.1761 | 25.0704 | 40.0737 | 32.3362 | 39.6873 | -0.5834 | 0.4530 |
| Tb927.9.9450 | 587.9534 | 509.2440 | 601.6892 | 903.3119 | 811.1755 | 828.6709 | -0.5845 | 4.1620 |
| Tb927.9.12290 | 538.1269 | 542.5590 | 559.0696 | 809.9292 | 846.2833 | 806.8428 | -0.5863 | 5.3511 |
| Tb927.8.4050 | 9.9653 | 7.1389 | 7.5211 | 14.7059 | 15.0902 | 6.7468 | -0.5875 | 0.1999 |
| Tb927.10.2440 | 395.2907 | 356.9467 | 245.6898 | 493.3840 | 516.7625 | 482.9945 | -0.5879 | 1.9595 |
| Tb927.11.700 | 581.3099 | 590.1519 | 742.0834 | 954.0474 | 973.1642 | 955.2733 | -0.5881 | 4.0458 |
| Tb927.11.6680 | 56.4701 | 80.9079 | 112.8167 | 128.6769 | 142.8950 | 108.3463 | -0.5882 | 0.8140 |
| Tb927.5.1550 | 43.1830 | 99.9451 | 105.2956 | 171.6918 | 95.1607 | 111.5213 | -0.5898 | 0.5774 |
| Tb927.11.7360 | 1155.9762 | 1028.0066 | 1208.3925 | 1851.8446 | 1649.4517 | 1604.5576 | -0.5910 | 5.3287 |
| Tb927.11.10050 | 43.1830 | 38.0743 | 2.5070 | 65.8090 | 22.7893 | 36.5123 | -0.5911 | 0.2213 |
| Tb927.1.1540 | 69.7572 | 59.4911 | 130.3660 | 133.4563 | 112.0987 | 147.6368 | -0.5927 | 0.7162 |
| Tb927.9.15600 | 59.7919 | 26.1761 | 15.0422 | 55.1472 | 43.7308 | 49.6091 | -0.5929 | 0.3875 |
| Tb927.7.6370 | 6.6435 | 4.7593 | 2.5070 | 8.4559 | 3.0796 | 9.1281 | -0.5948 | 0.1414 |
| Tb927.4.5160 | 186.0192 | 230.8255 | 198.0560 | 345.5894 | 313.8147 | 273.8424 | -0.5963 | 1.8782 |
| Tb927.9.12950 | 63.1136 | 23.7964 | 72.7041 | 90.8091 | 76.3749 | 72.2309 | -0.5971 | 0.5264 |
| Tb927.2.1720 | 332.1771 | 147.5380 | 175.4927 | 336.0306 | 319.0500 | 327.0234 | -0.5988 | 0.9925 |
| Tb927.4.330 | 83.0443 | 78.5283 | 55.1548 | 125.3681 | 127.4968 | 73.8184 | -0.5990 | 0.6890 |
| Tb927.11.15810 | 149.4797 | 240.3441 | 160.4505 | 310.6628 | 244.5229 | 284.5580 | -0.5998 | 1.3465 |
| Tb927.4.1890 | 720.8243 | 1025.6269 | 1057.9702 | 1461.0344 | 1506.5567 | 1298.5685 | -0.6004 | 2.8926 |
| Tb927.7.6390 | 16.6089 | 69.0097 | 27.5774 | 73.8973 | 61.9006 | 38.8936 | -0.6017 | 0.3606 |

| | | | | | | | | |
|---|---|---|---|---|---|---|---|---|
| Tb927.11.3030 | 152.8015 | 161.8158 | 117.8308 | 248.1626 | 207.2593 | 200.0240 | -0.6019 | 1.4464 |
| Tb927.5.470 | 19.9306 | 9.5186 | 25.0704 | 15.0736 | 44.0388 | 23.0186 | -0.6021 | 0.2713 |
| Tb927.10.1150 | 159.4450 | 273.6592 | 132.8730 | 279.0451 | 287.6378 | 296.8610 | -0.6022 | 1.0885 |
| Tb927.2.2190 | 83.0443 | 30.9354 | 55.1548 | 83.4562 | 78.2227 | 90.4870 | -0.6028 | 0.6180 |
| Tb927.10.2370 | 385.3254 | 399.7803 | 661.8581 | 699.6347 | 823.8020 | 681.8278 | -0.6046 | 1.5979 |
| Tb927.8.8180 | 19.9306 | 64.2504 | 32.5915 | 34.1913 | 78.5307 | 67.4684 | -0.6047 | 0.3777 |
| Tb927.10.4720 | 53.1483 | 64.2504 | 12.5352 | 83.0885 | 51.7378 | 62.3091 | -0.6060 | 0.3813 |
| Tb927.3.585 | 29.8959 | 33.3150 | 32.5915 | 60.6620 | 41.2671 | 44.4498 | -0.6064 | 0.5335 |
| Tb927.10.10900 | 16.6089 | 21.4168 | 17.5493 | 29.7795 | 31.1043 | 24.2093 | -0.6067 | 0.3907 |
| Tb927.8.8020 | 63.1136 | 21.4168 | 40.1126 | 46.6913 | 71.1395 | 68.2622 | -0.6068 | 0.4759 |
| Tb927.11.9210 | 59.7919 | 33.3150 | 45.1267 | 48.1619 | 81.3023 | 78.5809 | -0.6078 | 0.5617 |
| Tb927.11.4360 | 59.7919 | 168.9548 | 52.6478 | 163.2359 | 145.6667 | 123.8244 | -0.6084 | 0.5318 |
| Tb927.6.220 | 6.6435 | 23.7964 | 15.0422 | 28.6766 | 31.4123 | 10.7156 | -0.6095 | 0.2503 |
| Tb927.4.2670 | 23.2524 | 66.6301 | 40.1126 | 65.0738 | 73.6032 | 63.4997 | -0.6096 | 0.5536 |
| Tb927.11.16830 | 76.4007 | 38.0743 | 112.8167 | 113.9710 | 105.3235 | 126.9994 | -0.6107 | 0.6373 |
| Tb927.11.11210 | 169.4103 | 123.7415 | 65.1830 | 218.0155 | 151.8259 | 173.0366 | -0.6121 | 0.7632 |
| Tb927.8.6190 | 9.9653 | 14.2779 | 7.5211 | 19.1177 | 12.3185 | 17.4624 | -0.6125 | 0.2637 |
| Tb927.8.2470 | 76.4007 | 128.5008 | 90.2534 | 190.0742 | 116.7181 | 148.4305 | -0.6130 | 0.8595 |
| Tb927.3.1880 | 176.0539 | 161.8158 | 180.5068 | 273.1627 | 252.2220 | 266.6987 | -0.6133 | 2.2168 |
| Tb927.11.12060 | 156.1232 | 180.8530 | 100.2815 | 252.2067 | 220.5018 | 196.4521 | -0.6152 | 1.1826 |
| Tb927.11.5280 | 99.6531 | 38.0743 | 137.8871 | 131.6181 | 128.4207 | 160.7336 | -0.6154 | 0.5850 |
| Tb927.10.12020 | 79.7225 | 83.2876 | 47.6337 | 117.6475 | 101.9359 | 101.9964 | -0.6160 | 0.8869 |
| Tb927.7.2040 | 215.9151 | 233.2052 | 300.8446 | 426.1044 | 371.0958 | 356.7888 | -0.6160 | 2.1158 |
| Tb927.10.7770 | 119.5837 | 107.0840 | 135.3801 | 163.9711 | 169.0719 | 222.2489 | -0.6169 | 1.2708 |
| Tb927.11.10960 | 23.2524 | 4.7593 | 25.0704 | 34.1913 | 17.5539 | 28.5749 | -0.6177 | 0.2787 |
| Tb927.10.8030 | 36.5395 | 38.0743 | 100.2815 | 97.7945 | 84.6899 | 88.5027 | -0.6194 | 0.5536 |
| Tb927.6.2240 | 215.9151 | 283.1777 | 408.6473 | 489.7076 | 474.5715 | 438.1478 | -0.6196 | 1.5822 |
| Tb927.8.6390 | 79.7225 | 116.6026 | 50.1408 | 142.2799 | 121.0296 | 116.6807 | -0.6201 | 0.7934 |
| Tb927.10.8260 | 16.6089 | 45.2133 | 25.0704 | 55.1472 | 33.8760 | 47.2279 | -0.6210 | 0.4293 |
| Tb927.3.1590 | 694.2501 | 721.0324 | 554.0555 | 1075.7390 | 1029.2135 | 923.5235 | -0.6224 | 3.8137 |
| Tb927.4.3090 | 53.1483 | 33.3150 | 35.0985 | 68.7502 | 44.3467 | 71.8340 | -0.6226 | 0.5713 |
| Tb927.11.8430 | 16.6089 | 59.4911 | 15.0422 | 37.8678 | 42.4989 | 62.3091 | -0.6226 | 0.3427 |
| Tb927.11.670 | 195.9845 | 83.2876 | 67.6900 | 207.7213 | 138.2755 | 181.7678 | -0.6238 | 0.6343 |
| Tb927.8.8320 | 298.9594 | 245.1034 | 225.6335 | 388.9719 | 377.5631 | 413.5417 | -0.6256 | 2.6887 |
| Tb927.4.3850 | 26.5742 | 28.5557 | 12.5352 | 27.9413 | 30.7963 | 45.2435 | -0.6261 | 0.3935 |
| Tb927.4.4470 | 1714.0337 | 2077.4299 | 1965.5181 | 3122.8048 | 2770.4383 | 3011.8693 | -0.6265 | 7.1094 |
| Tb927.3.1720 | 119.5837 | 88.0469 | 67.6900 | 150.3682 | 128.1128 | 142.0805 | -0.6278 | 1.0885 |
| Tb927.5.1750 | 99.6531 | 47.5929 | 115.3238 | 132.3534 | 108.0951 | 163.5117 | -0.6288 | 0.7244 |
| Tb927.9.8620 | 215.9151 | 99.9451 | 120.3378 | 206.2507 | 199.8682 | 260.7456 | -0.6297 | 0.9632 |
| Tb927.10.12140 | 79.7225 | 66.6301 | 142.9012 | 154.4123 | 153.0578 | 141.6837 | -0.6299 | 0.9009 |
| Tb927.3.2270 | 16.6089 | 21.4168 | 87.7463 | 71.6914 | 52.0458 | 73.0246 | -0.6300 | 0.3507 |
| Tb927.7.980 | 13.2871 | 28.5557 | 17.5493 | 24.2648 | 37.8795 | 31.3530 | -0.6312 | 0.3895 |
| Tb927.11.7390 | 63.1136 | 69.0097 | 37.6056 | 112.5004 | 79.4545 | 70.2465 | -0.6312 | 0.6735 |
| Tb927.8.3530 | 36.5395 | 40.4540 | 2.5070 | 58.0884 | 28.6406 | 35.7186 | -0.6316 | 0.2630 |
| Tb927.6.1450 | 192.6627 | 226.0663 | 213.0983 | 304.7805 | 341.8393 | 336.5483 | -0.6322 | 2.6054 |
| Tb927.1.2380 | 6.6435 | 59.4911 | 57.6619 | 65.0738 | 64.0564 | 67.0715 | -0.6352 | 0.3815 |
| Tb927.7.5700 | 298.9594 | 287.9370 | 386.0839 | 465.8104 | 521.6899 | 526.6505 | -0.6354 | 2.8141 |
| Tb927.9.10530 | 149.4797 | 85.6672 | 67.6900 | 172.7947 | 134.8879 | 156.3680 | -0.6361 | 0.8953 |
| Tb927.9.9940 | 292.3158 | 285.5574 | 288.3094 | 478.6781 | 485.6582 | 380.9981 | -0.6364 | 2.6502 |
| Tb927.3.630 | 259.0981 | 295.0760 | 596.6751 | 597.0609 | 652.2664 | 546.8910 | -0.6380 | 1.1059 |
| Tb927.10.1880 | 79.7225 | 35.6947 | 17.5493 | 61.3973 | 83.1501 | 57.9435 | -0.6381 | 0.4346 |
| Tb927.11.10860 | 119.5837 | 116.6026 | 122.8449 | 141.1770 | 229.4327 | 188.5147 | -0.6400 | 1.1797 |
| Tb927.10.7790 | 255.7763 | 230.8255 | 195.5490 | 358.4571 | 347.0747 | 353.6139 | -0.6418 | 2.7886 |
| Tb927.5.1480 | 49.8266 | 159.4362 | 90.2534 | 137.8681 | 203.2558 | 131.3650 | -0.6419 | 0.6424 |
| Tb927.11.2950 | 102.9749 | 254.6220 | 57.6619 | 197.7948 | 233.4362 | 220.2645 | -0.6431 | 0.5607 |
| Tb927.1.1690 | 9.9653 | 9.5186 | 30.0845 | 12.1324 | 24.0211 | 42.0685 | -0.6433 | 0.2587 |
| Tb927.9.12690 | 355.4295 | 304.5945 | 441.2388 | 566.5461 | 530.3129 | 623.8844 | -0.6435 | 2.6833 |
| Tb927.5.3670 | 53.1483 | 23.7964 | 2.5070 | 43.0149 | 43.1149 | 35.3217 | -0.6450 | 0.2738 |
| Tb927.10.4640 | 146.1579 | 126.1212 | 135.3801 | 166.9123 | 213.7266 | 255.1893 | -0.6451 | 1.3633 |
| Tb927.5.3850 | 212.5933 | 111.8433 | 80.2252 | 224.2655 | 218.0381 | 182.9585 | -0.6458 | 0.8549 |
| Tb927.7.5420 | 6.6435 | 4.7593 | 17.5493 | 11.3971 | 21.5574 | 12.6999 | -0.6467 | 0.2349 |
| Tb927.10.5510 | 259.0981 | 278.4184 | 278.2813 | 462.1339 | 376.6392 | 441.7197 | -0.6472 | 2.9170 |
| Tb927.7.7240 | 13.2871 | 45.2133 | 10.0282 | 31.6178 | 47.4264 | 30.1623 | -0.6486 | 0.3279 |
| Tb927.5.3200 | 86.3660 | 42.8336 | 55.1548 | 84.1915 | 80.6864 | 120.2525 | -0.6502 | 0.7316 |
| Tb927.10.12870 | 3.3218 | 57.1115 | 22.5633 | 29.4119 | 52.3538 | 51.5935 | -0.6531 | 0.2837 |
| Tb927.7.5350 | 641.1018 | 675.8191 | 616.7315 | 934.5620 | 1103.1247 | 1008.0575 | -0.6551 | 5.5094 |
| Tb927.11.15580 | 83.0443 | 14.2779 | 85.2393 | 84.9268 | 97.3164 | 102.7901 | -0.6559 | 0.4426 |
| Tb927.4.3840 | 122.9055 | 171.3344 | 157.9434 | 257.7215 | 180.4665 | 279.0017 | -0.6561 | 1.3343 |
| Tb927.4.5140 | 56.4701 | 28.5557 | 25.0704 | 61.3973 | 58.8210 | 49.6091 | -0.6589 | 0.5931 |
| Tb927.10.14440 | 269.0634 | 118.9822 | 258.2250 | 377.2072 | 323.6695 | 314.7203 | -0.6603 | 1.1404 |
| Tb927.11.16520 | 325.5335 | 249.8627 | 441.2388 | 521.6930 | 457.9415 | 627.8531 | -0.6608 | 1.6866 |
| Tb927.9.11330 | 106.2967 | 83.2876 | 45.1267 | 125.0004 | 112.0987 | 130.1743 | -0.6620 | 0.9002 |
| Tb927.6.2920 | 39.8612 | 47.5929 | 77.7182 | 87.8679 | 81.3023 | 94.8527 | -0.6620 | 0.8342 |
| Tb927.6.3060 | 79.7225 | 138.0194 | 40.1126 | 156.9858 | 101.3199 | 151.6055 | -0.6633 | 0.6180 |

| | | | | | | | | |
|---|---|---|---|---|---|---|---|---|
| Tb927.7.5320 | 149.4797 | 30.9354 | 75.2112 | 137.8681 | 129.6526 | 131.3650 | -0.6639 | 0.5535 |
| Tb927.10.2540 | 129.5491 | 76.1486 | 150.4223 | 172.4271 | 237.7477 | 152.0024 | -0.6649 | 0.9741 |
| Tb927.9.8100 | 9.9653 | 35.6947 | 30.0845 | 37.1325 | 32.0282 | 53.9747 | -0.6658 | 0.4244 |
| Tb927.1.1750 | 99.6531 | 90.4265 | 122.8449 | 148.1623 | 199.8682 | 148.8274 | -0.6669 | 1.2880 |
| Tb927.10.15510 | 13.2871 | 54.7318 | 50.1408 | 54.7796 | 69.5997 | 67.4684 | -0.6671 | 0.5263 |
| Tb927.4.2550 | 279.0287 | 321.2521 | 295.8305 | 525.7371 | 415.4426 | 488.5507 | -0.6698 | 3.0580 |
| Tb927.10.240 | 292.3158 | 525.9015 | 358.5065 | 636.7669 | 692.6096 | 553.2410 | -0.6707 | 1.8962 |
| Tb927.5.2240 | 6.6435 | 4.7593 | 22.5633 | 20.2207 | 13.5504 | 21.0343 | -0.6719 | 0.2645 |
| Tb927.10.8590 | 59.7919 | 28.5557 | 40.1126 | 65.8090 | 63.4405 | 71.8340 | -0.6737 | 0.7352 |
| Tb927.11.2560 | 395.2907 | 240.3441 | 303.3517 | 445.5898 | 477.6512 | 564.7503 | -0.6739 | 2.0959 |
| Tb927.11.4170 | 1189.1939 | 1020.8676 | 1125.6603 | 1789.3443 | 1686.0994 | 1837.9189 | -0.6747 | 8.7333 |
| Tb927.10.10960 | 9.9653 | 16.6575 | 25.0704 | 30.8825 | 24.6371 | 28.5749 | -0.6747 | 0.4131 |
| Tb927.1.1240 | 109.6184 | 45.2133 | 27.5774 | 83.4562 | 95.4686 | 106.7588 | -0.6756 | 0.5535 |
| Tb927.7.5945 | 152.8015 | 135.6398 | 200.5631 | 274.6333 | 249.4503 | 258.3643 | -0.6762 | 2.0325 |
| Tb927.1.1090 | 39.8612 | 35.6947 | 35.0985 | 63.6032 | 49.5821 | 63.1028 | -0.6765 | 0.7421 |
| Tb927.11.7830 | 222.5586 | 516.3829 | 441.2388 | 618.7521 | 647.3390 | 632.2187 | -0.6770 | 1.4571 |
| Tb927.11.6260 | 16.6089 | 47.5929 | 50.1408 | 62.8679 | 60.0529 | 64.2934 | -0.6788 | 0.6263 |
| Tb927.7.5730 | 122.9055 | 80.9079 | 92.7604 | 198.1624 | 131.8083 | 140.8899 | -0.6794 | 1.1211 |
| Tb927.11.10800 | 149.4797 | 149.9176 | 228.1405 | 313.9717 | 234.9760 | 299.2423 | -0.6796 | 1.5968 |
| Tb927.8.2930 | 29.8959 | 52.3522 | 25.0704 | 68.7502 | 54.8175 | 50.0060 | -0.6799 | 0.6186 |
| Tb927.8.5060 | 93.0096 | 73.7690 | 60.1689 | 114.3386 | 126.8809 | 119.0619 | -0.6818 | 1.2489 |
| Tb927.7.1950 | 9.9653 | 14.2779 | 2.5070 | 20.9560 | 17.2459 | 4.7625 | -0.6860 | 0.2060 |
| Tb927.3.4090 | 3.3218 | 9.5186 | 22.5633 | 23.1618 | 22.4813 | 12.6999 | -0.6860 | 0.2742 |
| Tb927.9.1920 | 13.2871 | 23.7964 | 37.6056 | 59.5590 | 33.5680 | 28.9717 | -0.6869 | 0.4211 |
| Tb927.1.3200 | 176.0539 | 157.0566 | 230.6475 | 285.6627 | 285.1741 | 338.1358 | -0.6871 | 2.0913 |
| Tb927.8.6490 | 13.2871 | 14.2779 | 37.6056 | 46.6913 | 40.9591 | 18.2562 | -0.6872 | 0.3517 |
| Tb927.11.370 | 1381.8566 | 1239.7950 | 1080.5336 | 2094.8601 | 1846.2403 | 2009.7650 | -0.6878 | 6.5844 |
| Tb927.10.1390 | 23.2524 | 42.8336 | 10.0282 | 41.5443 | 41.5751 | 40.4810 | -0.6891 | 0.4457 |
| Tb927.10.13970 | 298.9594 | 183.2327 | 220.6194 | 342.2806 | 391.7294 | 391.7137 | -0.6929 | 2.2034 |
| Tb927.11.10080 | 106.2967 | 35.6947 | 20.0563 | 63.9708 | 96.3925 | 96.8370 | -0.6953 | 0.4529 |
| Tb927.7.740 | 176.0539 | 221.3070 | 80.2252 | 291.9128 | 233.7442 | 247.2519 | -0.6955 | 0.9925 |
| Tb927.10.6860 | 23.2524 | 85.6672 | 25.0704 | 82.3532 | 69.5997 | 68.6590 | -0.6970 | 0.5001 |
| Tb927.11.16490 | 56.4701 | 159.4362 | 117.8308 | 180.8830 | 178.6187 | 189.3084 | -0.6977 | 1.0016 |
| Tb927.10.6920 | 186.0192 | 178.4734 | 100.2815 | 267.2803 | 241.7512 | 241.6957 | -0.6991 | 1.5685 |
| Tb927.9.7110 | 265.7417 | 240.3441 | 190.5349 | 381.2513 | 405.5877 | 338.5327 | -0.6992 | 2.6866 |
| Tb927.10.10930 | 13.2871 | 30.9354 | 7.5211 | 28.3089 | 26.4848 | 30.5592 | -0.7010 | 0.3785 |
| Tb927.10.10100 | 76.4007 | 28.5557 | 20.0563 | 62.5002 | 77.6068 | 58.3403 | -0.7034 | 0.5215 |
| Tb927.6.2140 | 89.6878 | 49.9725 | 67.6900 | 129.4122 | 77.6068 | 127.3962 | -0.7040 | 0.8579 |
| Tb927.7.3540 | 112.9402 | 149.9176 | 132.8730 | 197.0595 | 226.3531 | 225.8207 | -0.7043 | 2.0737 |
| Tb927.10.14180 | 49.8266 | 52.3522 | 87.7463 | 118.0151 | 120.1057 | 73.0246 | -0.7049 | 0.8156 |
| Tb927.3.3900 | 322.2118 | 399.7803 | 418.6754 | 632.3551 | 633.1727 | 604.8345 | -0.7053 | 4.7198 |
| Tb927.6.3220 | 59.7919 | 16.6575 | 35.0985 | 43.0149 | 67.1360 | 67.8653 | -0.7059 | 0.5245 |
| Tb927.1.2360 | 36.5395 | 45.2133 | 40.1126 | 72.4267 | 68.3679 | 59.1341 | -0.7065 | 0.8767 |
| Tb927.11.5400 | 33.2177 | 30.9354 | 32.5915 | 68.0149 | 48.0423 | 41.6717 | -0.7075 | 0.6533 |
| Tb927.9.13225 | 53.1483 | 42.8336 | 37.6056 | 87.5003 | 57.2812 | 71.8340 | -0.7083 | 0.8140 |
| Tb927.7.5360 | 102.9749 | 152.2973 | 110.3097 | 202.5742 | 190.3214 | 210.3427 | -0.7108 | 1.8547 |
| Tb927.4.2810 | 245.8110 | 152.2973 | 137.8871 | 341.9129 | 298.1085 | 230.1863 | -0.7126 | 1.4192 |
| Tb927.11.12510 | 89.6878 | 21.4168 | 67.6900 | 76.4708 | 106.8633 | 105.9651 | -0.7152 | 0.6033 |
| Tb927.10.10400 | 39.8612 | 4.7593 | 17.5493 | 41.5443 | 32.0282 | 25.3999 | -0.7173 | 0.3435 |
| Tb927.10.10460 | 3.3218 | 2.3796 | 2.5070 | 2.9412 | 5.2354 | 5.1593 | -0.7189 | 0.1467 |
| Tb927.4.440 | 102.9749 | 61.8708 | 122.8449 | 147.7946 | 179.2347 | 144.4618 | -0.7196 | 1.2144 |
| Tb927.9.14410 | 292.3158 | 383.1228 | 290.8165 | 580.1490 | 566.6526 | 452.8321 | -0.7228 | 2.9607 |
| Tb927.11.9690 | 146.1579 | 149.9176 | 208.0842 | 284.5598 | 272.2396 | 279.7955 | -0.7244 | 2.4729 |
| Tb927.9.2871 | 13.2871 | 16.6575 | 2.5070 | 23.5295 | 21.8654 | 7.9375 | -0.7250 | 0.2559 |
| Tb927.11.10110 | 69.7572 | 30.9354 | 25.0704 | 73.8973 | 75.4510 | 53.9747 | -0.7275 | 0.6360 |
| Tb927.8.3010 | 49.8266 | 78.5283 | 12.5352 | 108.4563 | 63.7484 | 61.5153 | -0.7286 | 0.4581 |
| Tb927.10.15610 | 89.6878 | 64.2504 | 52.6478 | 99.2650 | 114.5624 | 124.2213 | -0.7287 | 1.1823 |
| Tb927.3.2860 | 255.7763 | 318.8724 | 142.9012 | 417.2808 | 323.6695 | 448.4665 | -0.7291 | 1.3898 |
| Tb927.11.1620 | 29.8959 | 11.8982 | 37.6056 | 50.0002 | 42.8069 | 37.7029 | -0.7299 | 0.5361 |
| Tb927.11.7270 | 73.0790 | 111.8433 | 115.3238 | 159.9270 | 173.6913 | 171.0523 | -0.7322 | 1.7163 |
| Tb927.4.1870 | 126.2273 | 149.9176 | 120.3378 | 200.7360 | 208.4912 | 252.4112 | -0.7344 | 2.0736 |
| Tb927.5.3480 | 136.1926 | 276.0388 | 238.1687 | 376.4719 | 333.8323 | 382.5856 | -0.7347 | 1.8130 |
| Tb927.11.910 | 73.0790 | 147.5380 | 80.2252 | 125.3681 | 168.1480 | 211.5333 | -0.7350 | 0.9843 |
| Tb927.8.4990 | 26.5742 | 30.9354 | 72.7041 | 70.5885 | 74.8351 | 73.8184 | -0.7355 | 0.7024 |
| Tb927.9.16410 | 13.2871 | 2.3796 | 32.5915 | 36.0295 | 29.2565 | 15.0812 | -0.7355 | 0.2803 |
| Tb927.10.5440 | 129.5491 | 226.0663 | 42.6197 | 188.9712 | 234.3601 | 241.2988 | -0.7366 | 0.6518 |
| Tb927.11.2690 | 13.2871 | 83.2876 | 65.1830 | 108.8239 | 96.7005 | 68.6590 | -0.7368 | 0.5346 |
| Tb927.6.3700 | 152.8015 | 45.2133 | 55.1548 | 149.2652 | 140.7393 | 124.6181 | -0.7376 | 0.7140 |
| Tb927.1.1630 | 29.8959 | 16.6575 | 12.5352 | 23.8971 | 35.1078 | 37.3061 | -0.7384 | 0.4739 |
| Tb927.10.8200 | 93.0096 | 138.0194 | 127.8590 | 234.5596 | 168.4560 | 201.2146 | -0.7387 | 1.6603 |
| Tb927.4.2910 | 46.5048 | 38.0743 | 52.6478 | 51.8384 | 55.1254 | 122.2369 | -0.7405 | 0.6159 |
| Tb927.10.8790 | 59.7919 | 128.5008 | 90.2534 | 178.6771 | 131.5004 | 161.9242 | -0.7423 | 1.1821 |
| Tb927.9.2815 | 13.2871 | 16.6575 | 2.5070 | 23.1618 | 22.4813 | 8.3343 | -0.7425 | 0.2685 |
| Tb927.9.3580 | 9.9653 | 45.2133 | 35.0985 | 62.5002 | 44.9626 | 47.6248 | -0.7443 | 0.5445 |

| | | | | | | | | |
|---|---|---|---|---|---|---|---|---|
| Tb927.10.4980 | 793.9032 | 621.0873 | 671.8863 | 1198.1659 | 1192.7421 | 1093.7820 | -0.7461 | 6.8081 |
| Tb927.10.14890 | 205.9498 | 147.5380 | 132.8730 | 255.5156 | 269.1600 | 282.5736 | -0.7461 | 2.3547 |
| Tb927.8.3740 | 39.8612 | 23.7964 | 22.5633 | 41.9119 | 46.5025 | 53.5779 | -0.7466 | 0.6850 |
| Tb927.7.4970 | 9.9653 | 11.8982 | 10.0282 | 20.5883 | 8.6230 | 24.6061 | -0.7466 | 0.3116 |
| Tb927.9.2860 | 6.6435 | 14.2779 | 10.0282 | 20.9560 | 21.5574 | 10.3187 | -0.7473 | 0.3231 |
| Tb927.10.7510 | 172.7321 | 199.8902 | 95.2675 | 273.1627 | 270.6998 | 240.5050 | -0.7477 | 1.5566 |
| Tb927.1.1140 | 16.6089 | 38.0743 | 12.5352 | 36.3972 | 34.1839 | 44.4498 | -0.7531 | 0.5070 |
| Tb927.5.4150 | 102.9749 | 204.6495 | 120.3378 | 222.7949 | 263.0007 | 242.4894 | -0.7536 | 1.5445 |
| Tb927.7.5040 | 252.4546 | 207.0291 | 208.0842 | 374.2660 | 372.3277 | 372.2669 | -0.7542 | 4.0313 |
| Tb927.9.10670 | 132.8708 | 204.6495 | 300.8446 | 346.6924 | 375.7153 | 363.5357 | -0.7556 | 1.6766 |
| Tb927.7.4150 | 232.5240 | 254.6220 | 210.5912 | 388.6043 | 382.4905 | 408.3823 | -0.7561 | 4.1753 |
| Tb927.5.2960 | 16.6089 | 14.2779 | 42.6197 | 48.5296 | 36.3397 | 40.4810 | -0.7564 | 0.5215 |
| Tb927.10.12850 | 9.9653 | 16.6575 | 10.0282 | 23.8971 | 22.4813 | 16.2718 | -0.7576 | 0.3986 |
| Tb927.3.4760 | 23.2524 | 35.6947 | 37.6056 | 55.5149 | 52.9697 | 57.1497 | -0.7581 | 0.8311 |
| Tb927.11.4670 | 43.1830 | 73.7690 | 120.3378 | 163.6035 | 152.1339 | 89.6933 | -0.7591 | 0.8042 |
| Tb927.4.250 | 6.6435 | 26.1761 | 17.5493 | 42.6472 | 26.4848 | 18.2562 | -0.7599 | 0.3864 |
| Tb927.10.2010 | 229.2022 | 309.3538 | 250.7038 | 438.9721 | 449.3185 | 456.8008 | -0.7604 | 4.1162 |
| Tb927.10.4270 | 9.9653 | 47.5929 | 17.5493 | 30.5148 | 63.7484 | 35.7186 | -0.7628 | 0.4153 |
| Tb927.11.4000 | 56.4701 | 23.7964 | 42.6197 | 66.1767 | 72.0634 | 66.6747 | -0.7651 | 0.8508 |
| Tb927.11.13660 | 239.1675 | 204.6495 | 127.8590 | 286.0304 | 338.1438 | 341.3108 | -0.7654 | 1.9869 |
| Tb927.5.3180 | 13.2871 | 9.5186 | 37.6056 | 28.6766 | 34.4919 | 40.4810 | -0.7660 | 0.4426 |
| Tb927.11.9310 | 29.8959 | 7.1389 | 22.5633 | 40.0737 | 26.7928 | 32.1467 | -0.7662 | 0.4581 |
| Tb927.11.16950 | 132.8708 | 138.0194 | 105.2956 | 211.3978 | 205.4116 | 222.2489 | -0.7668 | 2.4687 |
| Tb927.11.7930 | 46.5048 | 57.1115 | 22.5633 | 83.4562 | 74.5271 | 56.3560 | -0.7671 | 0.7587 |
| Tb927.3.4870 | 76.4007 | 73.7690 | 175.4927 | 205.8831 | 164.1445 | 187.3241 | -0.7672 | 1.0507 |
| Tb927.3.3980 | 83.0443 | 240.3441 | 350.9854 | 361.7659 | 348.3066 | 445.6884 | -0.7682 | 0.8981 |
| Tb927.11.1970 | 126.2273 | 102.3247 | 82.7323 | 187.5006 | 169.6878 | 168.2742 | -0.7686 | 1.9478 |
| Tb927.9.2140 | 102.9749 | 138.0194 | 110.3097 | 213.2360 | 183.8541 | 206.7708 | -0.7718 | 2.2351 |
| Tb927.6.1690 | 288.9941 | 278.4184 | 195.5490 | 458.4574 | 411.7470 | 428.6229 | -0.7730 | 3.3503 |
| Tb927.10.4800 | 69.7572 | 102.3247 | 55.1548 | 127.5740 | 119.4898 | 144.0649 | -0.7753 | 1.3338 |
| Tb927.9.11260 | 179.3756 | 59.4911 | 87.7463 | 183.0889 | 170.3037 | 197.2459 | -0.7756 | 0.9953 |
| Tb927.7.4290 | 195.9845 | 425.9564 | 428.7036 | 654.0464 | 573.7357 | 582.6096 | -0.7757 | 1.8087 |
| Tb927.4.920 | 49.8266 | 199.8902 | 90.2534 | 232.3537 | 171.8436 | 184.5460 | -0.7769 | 0.7964 |
| Tb927.3.4940 | 19.9306 | 7.1389 | 27.5774 | 39.7060 | 27.4087 | 25.7967 | -0.7770 | 0.4487 |
| Tb927.10.4620 | 66.4354 | 92.8061 | 77.7182 | 132.7210 | 141.0472 | 136.1274 | -0.7782 | 1.7676 |
| Tb927.9.11810 | 6.6435 | 33.3150 | 60.1689 | 72.0591 | 59.4369 | 43.6560 | -0.7795 | 0.4680 |
| Tb927.11.2090 | 19.9306 | 16.6575 | 47.6337 | 34.9266 | 71.7555 | 38.8936 | -0.7815 | 0.5028 |
| Tb927.9.2891 | 39.8612 | 85.6672 | 80.2252 | 138.9711 | 125.9570 | 94.0589 | -0.7821 | 1.0711 |
| Tb927.9.13250 | 79.7225 | 66.6301 | 130.3660 | 148.8976 | 183.8541 | 144.4618 | -0.7828 | 1.3397 |
| Tb927.10.3040 | 16.6089 | 9.5186 | 87.7463 | 62.8679 | 60.0529 | 74.6121 | -0.7837 | 0.3874 |
| Tb927.6.4340 | 43.1830 | 28.5557 | 50.1408 | 76.1032 | 82.2262 | 50.4029 | -0.7838 | 0.8233 |
| Tb927.9.2865 | 3.3218 | 16.6575 | 12.5352 | 26.4707 | 20.9415 | 10.3187 | -0.7867 | 0.3222 |
| Tb927.9.4050 | 33.2177 | 78.5283 | 22.5633 | 77.5738 | 85.3058 | 71.4371 | -0.7872 | 0.6920 |
| Tb927.8.880 | 49.8266 | 52.3522 | 42.6197 | 122.4269 | 57.2812 | 70.2465 | -0.7877 | 0.7972 |
| Tb927.8.3120 | 3.3218 | 2.3796 | 7.5211 | 8.0883 | 13.2424 | 1.5875 | -0.7889 | 0.1760 |
| Tb927.10.13420 | 129.5491 | 147.5380 | 275.7742 | 312.8687 | 316.5863 | 331.3890 | -0.7892 | 1.6535 |
| Tb927.11.2780 | 3.3218 | 14.2779 | 57.6619 | 44.4854 | 52.0458 | 35.7186 | -0.7895 | 0.3517 |
| Tb927.8.7250 | 102.9749 | 71.3893 | 102.7886 | 140.8093 | 186.0099 | 149.2243 | -0.7897 | 1.6499 |
| Tb927.3.3230 | 26.5742 | 4.7593 | 17.5493 | 31.6178 | 24.6371 | 25.7967 | -0.7904 | 0.4237 |
| Tb927.7.1172 | 76.4007 | 21.4168 | 30.0845 | 64.3385 | 84.6899 | 66.6747 | -0.7919 | 0.6575 |
| Tb927.6.4710 | 116.2620 | 111.8433 | 223.1264 | 241.9126 | 313.1987 | 229.3926 | -0.7926 | 1.4289 |
| Tb927.4.4110 | 13.2871 | 38.0743 | 30.0845 | 67.6473 | 48.9662 | 26.9874 | -0.7929 | 0.5204 |
| Tb927.7.3270 | 69.7572 | 121.3619 | 52.6478 | 133.0887 | 133.9641 | 158.7492 | -0.7944 | 1.1806 |
| Tb927.3.3260 | 308.9247 | 249.8627 | 260.7320 | 473.5310 | 466.5645 | 474.2633 | -0.7961 | 5.2779 |
| Tb927.10.2020 | 239.1675 | 271.2795 | 228.1405 | 417.2808 | 431.4567 | 438.1478 | -0.7981 | 5.0145 |
| Tb927.7.6570 | 29.8959 | 49.9725 | 2.5070 | 48.5296 | 50.8140 | 44.0529 | -0.7983 | 0.3895 |
| Tb927.2.5800 | 189.3409 | 61.8708 | 77.7182 | 203.3095 | 143.5109 | 217.4864 | -0.7987 | 0.8881 |
| Tb927.10.4760 | 205.9498 | 121.3619 | 152.9293 | 289.7069 | 297.8006 | 239.3144 | -0.7991 | 2.2011 |
| Tb927.2.2500 | 66.4354 | 116.6026 | 70.1971 | 172.4271 | 118.2579 | 155.5742 | -0.8039 | 1.3213 |
| Tb927.5.3350 | 66.4354 | 85.6672 | 95.2675 | 166.5447 | 143.8189 | 125.0150 | -0.8042 | 1.6735 |
| Tb927.11.14280 | 365.3948 | 340.2892 | 310.8728 | 631.6198 | 623.0099 | 515.5380 | -0.8042 | 4.8914 |
| Tb927.11.16600 | 46.5048 | 23.7964 | 10.0282 | 43.3825 | 48.6582 | 44.4498 | -0.8042 | 0.5716 |
| Tb927.9.4360 | 102.9749 | 80.9079 | 82.7323 | 141.1770 | 166.6082 | 154.3836 | -0.8054 | 2.0026 |
| Tb927.9.2290 | 13.2871 | 4.7593 | 50.1408 | 29.4119 | 39.4193 | 51.1966 | -0.8059 | 0.3650 |
| Tb927.8.6210 | 3.3218 | 35.6947 | 32.5915 | 52.9414 | 34.1839 | 41.6717 | -0.8070 | 0.4590 |
| Tb927.7.6380 | 76.4007 | 59.4911 | 32.5915 | 104.4121 | 109.0190 | 77.7871 | -0.8078 | 1.0057 |
| Tb927.6.490 | 13.2871 | 26.1761 | 50.1408 | 45.5884 | 59.4369 | 54.7685 | -0.8078 | 0.6464 |
| Tb927.10.7870 | 9.9653 | 28.5557 | 32.5915 | 54.7796 | 36.6476 | 36.1154 | -0.8089 | 0.5882 |
| Tb927.4.780 | 89.6878 | 166.5751 | 87.7463 | 237.5008 | 191.8612 | 178.1960 | -0.8090 | 1.4663 |
| Tb927.7.7150 | 79.7225 | 33.3150 | 70.1971 | 100.3680 | 90.5412 | 126.6025 | -0.8106 | 1.0205 |
| Tb927.3.910 | 408.5778 | 523.5219 | 416.1684 | 720.5907 | 833.9648 | 819.1459 | -0.8112 | 5.6490 |
| Tb927.6.2640 | 172.7321 | 90.4265 | 130.3660 | 209.9272 | 253.4538 | 219.0739 | -0.8116 | 1.8949 |
| Tb927.4.120 | 16.6089 | 99.9451 | 17.5493 | 91.9121 | 65.9042 | 80.9621 | -0.8117 | 0.4592 |
| Tb927.10.16070 | 225.8804 | 195.1309 | 175.4927 | 351.4718 | 362.4729 | 327.0234 | -0.8120 | 3.9889 |

| | | | | | | | | |
|---|---|---|---|---|---|---|---|---|
| Tb927.10.10030 | 46.5048 | 23.7964 | 7.5211 | 56.9855 | 44.6547 | 32.5436 | -0.8213 | 0.4914 |
| Tb927.1.1680 | 112.9402 | 121.3619 | 250.7038 | 305.1481 | 275.6272 | 281.3830 | -0.8222 | 1.5388 |
| Tb927.9.15000 | 79.7225 | 47.5929 | 15.0422 | 91.9121 | 96.7005 | 59.1341 | -0.8228 | 0.6216 |
| Tb927.10.5050 | 408.5778 | 290.3167 | 305.8587 | 646.3257 | 563.5729 | 554.8285 | -0.8228 | 4.3572 |
| Tb927.10.7720 | 13.2871 | 45.2133 | 7.5211 | 33.4560 | 46.8104 | 38.4967 | -0.8231 | 0.4466 |
| Tb927.9.4420 | 16.6089 | 14.2779 | 55.1548 | 68.0149 | 45.2706 | 40.4810 | -0.8239 | 0.5238 |
| Tb927.10.8630 | 73.0790 | 76.1486 | 95.2675 | 131.6181 | 155.5215 | 147.6368 | -0.8249 | 1.9539 |
| Tb927.10.1310 | 29.8959 | 73.7690 | 67.6900 | 96.3239 | 107.4792 | 105.9651 | -0.8264 | 1.1678 |
| Tb927.6.3000 | 242.4893 | 202.2698 | 208.0842 | 345.9571 | 404.9718 | 401.2386 | -0.8269 | 4.2010 |
| Tb927.8.4850 | 302.2811 | 349.8078 | 220.6194 | 519.4871 | 456.7097 | 572.2909 | -0.8271 | 3.2749 |
| Tb927.5.1260 | 116.2620 | 111.8433 | 80.2252 | 178.3094 | 171.2276 | 196.0553 | -0.8299 | 2.2574 |
| Tb927.6.2780 | 172.7321 | 133.2601 | 152.9293 | 265.4421 | 266.3883 | 278.6049 | -0.8302 | 3.5380 |
| Tb927.8.7740 | 415.2213 | 437.8547 | 503.9147 | 779.7821 | 857.9859 | 784.2211 | -0.8322 | 7.6006 |
| Tb927.7.1025 | 63.1136 | 47.5929 | 72.7041 | 135.2946 | 78.5307 | 112.7119 | -0.8348 | 1.1571 |
| Tb927.6.4130 | 112.9402 | 64.2504 | 112.8167 | 169.8535 | 182.6223 | 160.3367 | -0.8349 | 1.8238 |
| Tb927.8.5540 | 79.7225 | 64.2504 | 150.4223 | 205.8831 | 175.2311 | 146.4461 | -0.8371 | 1.2494 |
| Tb927.9.15260 | 29.8959 | 66.6301 | 30.0845 | 91.1768 | 65.9042 | 72.6278 | -0.8392 | 0.8844 |
| Tb927.10.12900 | 6.6435 | 16.6575 | 7.5211 | 21.3236 | 16.0141 | 19.0499 | -0.8393 | 0.4095 |
| Tb927.11.15290 | 122.9055 | 104.7044 | 32.5915 | 156.9858 | 177.0789 | 127.7931 | -0.8394 | 0.9111 |
| Tb927.3.4550 | 79.7225 | 80.9079 | 115.3238 | 141.1770 | 162.2967 | 192.8803 | -0.8406 | 1.8162 |
| Tb927.11.14190 | 282.3505 | 304.5945 | 248.1968 | 537.5018 | 451.4743 | 507.6006 | -0.8411 | 5.0318 |
| Tb927.6.400 | 66.4354 | 80.9079 | 60.1689 | 148.8976 | 110.5588 | 113.5057 | -0.8414 | 1.5723 |
| Tb927.11.8775 | 19.9306 | 23.7964 | 57.6619 | 64.3385 | 73.6032 | 46.0373 | -0.8438 | 0.7000 |
| Tb927.9.3860 | 26.5742 | 30.9354 | 105.2956 | 135.6622 | 69.5997 | 89.6933 | -0.8449 | 0.6189 |
| Tb927.11.3370 | 13.2871 | 11.8982 | 7.5211 | 23.1618 | 21.2495 | 13.8906 | -0.8491 | 0.4307 |
| Tb927.10.10490 | 3.3218 | 2.3796 | 2.5070 | 2.9412 | 4.9274 | 6.7468 | -0.8492 | 0.1827 |
| Tb927.2.2510 | 83.0443 | 9.5186 | 75.2112 | 119.1181 | 87.1536 | 92.8683 | -0.8493 | 0.5633 |
| Tb927.11.1950 | 49.8266 | 7.1389 | 22.5633 | 56.9855 | 44.9626 | 37.3061 | -0.8509 | 0.5103 |
| Tb927.9.10370 | 56.4701 | 78.5283 | 25.0704 | 116.1769 | 74.8351 | 98.4245 | -0.8530 | 0.8850 |
| Tb927.9.8905 | 33.2177 | 57.1115 | 35.0985 | 63.6032 | 92.0810 | 73.4215 | -0.8544 | 1.0386 |
| Tb927.11.8740 | 29.8959 | 66.6301 | 10.0282 | 62.8679 | 54.8175 | 76.5965 | -0.8552 | 0.5693 |
| Tb927.7.1760 | 202.6280 | 142.7787 | 235.6616 | 362.8689 | 363.3968 | 323.4515 | -0.8577 | 3.0942 |
| Tb927.1.5150 | 49.8266 | 161.8158 | 112.8167 | 199.2654 | 199.8682 | 197.6428 | -0.8591 | 1.2792 |
| Tb927.7.2120 | 338.8206 | 299.8353 | 278.2813 | 503.6782 | 619.6223 | 533.3973 | -0.8593 | 5.2341 |
| Tb927.10.11270 | 76.4007 | 118.9822 | 47.6337 | 160.2947 | 125.3411 | 157.1617 | -0.8594 | 1.2844 |
| Tb927.7.1410 | 16.6089 | 54.7318 | 57.6619 | 71.6914 | 54.8175 | 111.9182 | -0.8600 | 0.7143 |
| Tb927.10.7750 | 33.2177 | 11.8982 | 12.5352 | 34.1913 | 33.5680 | 33.3373 | -0.8608 | 0.5943 |
| Tb927.4.1740 | 56.4701 | 173.7141 | 145.4082 | 248.8979 | 214.9584 | 228.2020 | -0.8633 | 1.3523 |
| Tb927.11.8300 | 428.5084 | 304.5945 | 288.3094 | 605.1491 | 655.3460 | 584.5940 | -0.8645 | 4.6300 |
| Tb927.2.5230 | 73.0790 | 49.9725 | 200.5631 | 198.1624 | 183.2382 | 211.1364 | -0.8674 | 0.8886 |
| Tb927.7.4760 | 222.5586 | 280.7981 | 358.5065 | 464.3398 | 583.2826 | 533.7942 | -0.8678 | 3.6149 |
| Tb927.10.7300 | 6.6435 | 38.0743 | 40.1126 | 38.2354 | 66.2121 | 54.3716 | -0.8702 | 0.5931 |
| Tb927.8.1150 | 56.4701 | 64.2504 | 32.5915 | 93.3827 | 92.3890 | 94.0589 | -0.8716 | 1.3436 |
| Tb927.3.3280 | 139.5144 | 152.2973 | 160.4505 | 268.0156 | 295.0289 | 267.0955 | -0.8716 | 3.9704 |
| Tb927.2.2460 | 106.2967 | 114.2230 | 97.7745 | 185.6624 | 225.4292 | 172.2429 | -0.8742 | 2.4918 |
| Tb927.8.2050 | 63.1136 | 52.3522 | 75.2112 | 109.9268 | 121.6455 | 117.4744 | -0.8742 | 1.8088 |
| Tb927.1.400 | 56.4701 | 64.2504 | 20.0563 | 80.8826 | 69.5997 | 107.5526 | -0.8794 | 0.8719 |
| Tb927.11.5030 | 202.6280 | 214.1680 | 152.9293 | 378.3101 | 315.6624 | 354.4076 | -0.8818 | 3.7700 |
| Tb927.5.1570 | 23.2524 | 42.8336 | 47.6337 | 69.1179 | 76.3749 | 67.8653 | -0.8821 | 1.1388 |
| Tb927.9.14480 | 112.9402 | 102.3247 | 188.0279 | 266.9127 | 193.4010 | 285.7486 | -0.8826 | 1.7995 |
| Tb927.3.1180 | 116.2620 | 54.7318 | 62.6760 | 129.0446 | 148.7463 | 145.6524 | -0.8850 | 1.5317 |
| Tb927.3.4270 | 9.9653 | 45.2133 | 75.2112 | 100.7356 | 84.6899 | 59.5310 | -0.8855 | 0.6359 |
| Tb927.10.3860 | 79.7225 | 92.8061 | 2.5070 | 135.6622 | 76.9908 | 109.9338 | -0.8859 | 0.4246 |
| Tb927.8.6770 | 112.9402 | 123.7415 | 140.3942 | 229.4125 | 244.5229 | 227.0114 | -0.8882 | 3.5380 |
| Tb927.2.2900 | 3.3218 | 19.0372 | 55.1548 | 53.3090 | 55.7414 | 37.3061 | -0.8901 | 0.4559 |
| Tb927.4.3650 | 9.9653 | 30.9354 | 15.0422 | 26.8383 | 47.4264 | 31.7498 | -0.8915 | 0.5742 |
| Tb927.10.1250 | 29.8959 | 4.7593 | 70.1971 | 77.5738 | 66.8280 | 50.7997 | -0.8968 | 0.4762 |
| Tb927.10.3710 | 9.9653 | 11.8982 | 7.5211 | 27.5736 | 21.5574 | 5.5562 | -0.8968 | 0.3393 |
| Tb927.7.7270 | 282.3505 | 268.8999 | 335.9432 | 505.1488 | 577.1233 | 574.6721 | -0.8998 | 6.1202 |
| Tb927.8.8040 | 239.1675 | 502.1051 | 376.0558 | 656.9875 | 833.0409 | 608.4063 | -0.9013 | 2.5383 |
| Tb927.8.5870 | 13.2871 | 61.8708 | 30.0845 | 67.2796 | 72.0634 | 61.9122 | -0.9017 | 0.7754 |
| Tb927.11.9010 | 6.6435 | 9.5186 | 7.5211 | 12.5000 | 19.7097 | 12.6999 | -0.9115 | 0.4000 |
| Tb927.4.830 | 136.1926 | 99.9451 | 90.2534 | 185.2948 | 236.2079 | 186.1334 | -0.9118 | 2.4349 |
| Tb927.7.890 | 13.2871 | 2.3796 | 5.0141 | 12.5000 | 12.6265 | 11.9062 | -0.9141 | 0.3354 |
| Tb927.8.6590 | 298.9594 | 306.9742 | 177.9997 | 505.8841 | 445.9309 | 521.8880 | -0.9144 | 3.4022 |
| Tb927.2.5650 | 53.1483 | 38.0743 | 50.1408 | 100.7356 | 99.1642 | 64.6903 | -0.9148 | 1.2618 |
| Tb927.11.6650 | 6.6435 | 2.3796 | 5.0141 | 9.9265 | 6.7752 | 9.1281 | -0.9167 | 0.2846 |
| Tb927.11.16090 | 23.2524 | 33.3150 | 2.5070 | 26.8383 | 34.1839 | 50.4029 | -0.9174 | 0.4557 |
| Tb927.10.10480 | 3.3218 | 2.3796 | 2.5070 | 4.0441 | 4.9274 | 6.3500 | -0.9180 | 0.2106 |
| Tb927.1.2340 | 16.6089 | 42.8336 | 42.6197 | 69.4855 | 63.4405 | 64.6903 | -0.9195 | 1.0540 |
| Tb927.11.9670 | 79.7225 | 278.4184 | 183.0138 | 371.3248 | 351.3862 | 310.3547 | -0.9197 | 1.4289 |
| Tb927.11.13460 | 16.6089 | 21.4168 | 80.2252 | 78.6767 | 89.3094 | 58.3403 | -0.9205 | 0.6483 |
| Tb927.9.3170 | 9.9653 | 38.0743 | 5.0141 | 54.0443 | 18.4778 | 29.7655 | -0.9229 | 0.3994 |
| Tb927.3.590 | 39.8612 | 2.3796 | 12.5352 | 36.7648 | 29.5645 | 33.7342 | -0.9242 | 0.4251 |

| | | | | | | | | |
|---|---|---|---|---|---|---|---|---|
| Tb927.9.1500 | 23.2524 | 49.9725 | 67.6900 | 101.1033 | 89.6173 | 82.1527 | -0.9265 | 1.1866 |
| Tb927.11.10370 | 6.6435 | 30.9354 | 25.0704 | 45.5884 | 47.4264 | 29.3686 | -0.9266 | 0.6375 |
| Tb927.8.3060 | 219.2369 | 92.8061 | 97.7745 | 241.1773 | 231.5884 | 296.8610 | -0.9286 | 1.6013 |
| Tb927.10.14170 | 219.2369 | 121.3619 | 215.6053 | 306.6187 | 346.4588 | 401.6355 | -0.9318 | 2.6516 |
| Tb927.11.2190 | 3.3218 | 23.7964 | 30.0845 | 38.9707 | 41.5751 | 32.1467 | -0.9342 | 0.5901 |
| Tb927.4.5790 | 36.5395 | 59.4911 | 40.1126 | 125.7357 | 95.1607 | 40.8779 | -0.9348 | 0.8130 |
| Tb927.8.1000 | 106.2967 | 30.9354 | 45.1267 | 133.8240 | 77.9147 | 130.5712 | -0.9356 | 0.9054 |
| Tb927.5.3100 | 23.2524 | 21.4168 | 125.3519 | 101.8386 | 112.7146 | 113.5057 | -0.9374 | 0.6246 |
| Tb927.7.7110 | 53.1483 | 95.1858 | 47.6337 | 141.5446 | 125.0331 | 112.3151 | -0.9375 | 1.5693 |
| Tb927.11.310 | 6.6435 | 2.3796 | 10.0282 | 13.6030 | 9.5469 | 13.0968 | -0.9380 | 0.3470 |
| Tb927.3.1790 | 106.2967 | 42.8336 | 37.6056 | 131.9857 | 105.0155 | 113.5057 | -0.9397 | 1.1404 |
| Tb927.7.280 | 23.2524 | 9.5186 | 72.7041 | 95.2209 | 50.1980 | 57.9435 | -0.9405 | 0.5535 |
| Tb927.4.4080 | 39.8612 | 14.2779 | 52.6478 | 62.8679 | 64.0564 | 76.5965 | -0.9414 | 0.8974 |
| Tb927.7.7340 | 126.2273 | 40.4540 | 22.5633 | 125.3681 | 133.9641 | 97.2339 | -0.9417 | 0.7549 |
| Tb927.10.140 | 29.8959 | 21.4168 | 37.6056 | 62.5002 | 55.7414 | 52.3872 | -0.9445 | 1.0943 |
| Tb927.11.15675 | 26.5742 | 14.2779 | 2.5070 | 39.7060 | 12.0106 | 29.7655 | -0.9450 | 0.3903 |
| Tb927.2.4980 | 66.4354 | 16.6575 | 55.1548 | 59.5590 | 109.0190 | 94.0589 | -0.9468 | 0.8311 |
| Tb927.5.3690 | 102.9749 | 59.4911 | 115.3238 | 185.6624 | 153.3658 | 194.0709 | -0.9485 | 2.0297 |
| Tb927.11.7660 | 212.5933 | 154.6769 | 125.3519 | 283.8245 | 322.1297 | 335.3577 | -0.9489 | 3.3823 |
| Tb927.3.3360 | 79.7225 | 30.9354 | 55.1548 | 92.6474 | 102.8598 | 119.0619 | -0.9505 | 1.3408 |
| Tb927.6.450 | 23.2524 | 52.3522 | 45.1267 | 74.6326 | 120.1057 | 41.2748 | -0.9507 | 0.7865 |
| Tb927.6.2890 | 3.3218 | 71.3893 | 10.0282 | 55.1472 | 44.0388 | 67.8653 | -0.9520 | 0.4066 |
| Tb927.11.16720 | 23.2524 | 52.3522 | 45.1267 | 63.6032 | 100.3961 | 73.8184 | -0.9536 | 1.1245 |
| Tb927.10.9450 | 23.2524 | 16.6575 | 22.5633 | 42.2796 | 38.1875 | 39.6873 | -0.9546 | 0.9041 |
| Tb927.10.13640 | 16.6089 | 42.8336 | 17.5493 | 58.4561 | 57.5891 | 35.7186 | -0.9554 | 0.7651 |
| Tb927.10.8280 | 76.4007 | 78.5283 | 65.1830 | 135.6622 | 152.1339 | 138.5087 | -0.9561 | 2.5603 |
| Tb927.10.1430 | 43.1830 | 104.7044 | 50.1408 | 101.1033 | 153.3658 | 135.3337 | -0.9592 | 1.2848 |
| Tb927.8.3970 | 146.1579 | 199.8902 | 167.9716 | 348.8982 | 348.6145 | 309.5610 | -0.9602 | 4.7342 |
| Tb927.1.1760 | 53.1483 | 45.2133 | 82.7323 | 105.8827 | 114.5624 | 133.3493 | -0.9615 | 1.7163 |
| Tb927.6.1830 | 29.8959 | 111.8433 | 17.5493 | 100.0003 | 111.4827 | 102.3932 | -0.9629 | 0.6957 |
| Tb927.9.3010 | 89.6878 | 40.4540 | 32.5915 | 100.0003 | 128.4207 | 82.5496 | -0.9650 | 1.1078 |
| Tb927.11.14290 | 129.5491 | 140.3990 | 32.5915 | 206.6184 | 201.7160 | 180.1803 | -0.9654 | 1.1071 |
| Tb927.6.4220 | 96.3314 | 85.6672 | 208.0842 | 279.0451 | 259.6131 | 226.6145 | -0.9662 | 1.7172 |
| Tb927.11.2235 | 46.5048 | 59.4911 | 7.5211 | 76.1032 | 56.6653 | 88.5027 | -0.9668 | 0.6760 |
| Tb927.11.1730 | 132.8708 | 83.2876 | 105.2956 | 193.3830 | 223.2734 | 204.7865 | -0.9681 | 3.0291 |
| Tb927.10.12190 | 29.8959 | 45.2133 | 32.5915 | 56.6178 | 89.9253 | 65.8809 | -0.9683 | 1.1748 |
| Tb927.7.6600 | 33.2177 | 30.9354 | 17.5493 | 66.9120 | 52.3538 | 39.2904 | -0.9688 | 0.9222 |
| Tb927.10.6200 | 99.6531 | 130.8805 | 45.1267 | 198.5301 | 149.6702 | 191.2928 | -0.9688 | 1.4795 |
| Tb927.10.9445 | 122.9055 | 109.4637 | 62.6760 | 209.1919 | 147.5144 | 217.4864 | -0.9698 | 1.9000 |
| Tb927.11.500 | 33.2177 | 9.5186 | 5.0141 | 24.2648 | 22.1734 | 43.6560 | -0.9700 | 0.4699 |
| Tb927.9.6350 | 69.7572 | 78.5283 | 35.0985 | 91.1768 | 158.6011 | 108.3463 | -0.9704 | 1.2687 |
| Tb927.11.9040 | 19.9306 | 30.9354 | 30.0845 | 54.4120 | 72.0634 | 33.7342 | -0.9709 | 0.8573 |
| Tb927.10.9465 | 39.8612 | 21.4168 | 7.5211 | 43.7501 | 39.4193 | 48.0216 | -0.9713 | 0.7057 |
| Tb927.9.2220 | 205.9498 | 59.4911 | 67.6900 | 203.6772 | 232.2044 | 208.3583 | -0.9735 | 1.1476 |
| Tb927.6.3840 | 26.5742 | 35.6947 | 2.5070 | 47.7943 | 33.5680 | 45.6404 | -0.9756 | 0.5389 |
| Tb927.8.2720 | 9.9653 | 116.6026 | 30.0845 | 87.5003 | 76.6829 | 148.8274 | -0.9788 | 0.5607 |
| Tb927.11.2660 | 408.5778 | 537.7997 | 478.8443 | 945.2238 | 898.3291 | 981.0701 | -0.9790 | 10.1973 |
| Tb927.11.13480 | 9.9653 | 28.5557 | 20.0563 | 41.1766 | 41.5751 | 35.7186 | -0.9791 | 0.8199 |
| Tb927.9.15829 | 132.8708 | 287.9370 | 92.7604 | 368.3836 | 316.2784 | 334.1671 | -0.9812 | 1.5613 |
| Tb927.10.8170 | 122.9055 | 47.5929 | 80.2252 | 171.3241 | 141.6631 | 174.2273 | -0.9819 | 1.6941 |
| Tb927.9.2055 | 53.1483 | 76.1486 | 42.6197 | 140.8093 | 101.6279 | 100.0120 | -0.9868 | 1.6181 |
| Tb927.10.4940 | 159.4450 | 166.5751 | 142.9012 | 317.2805 | 261.7689 | 351.6295 | -0.9886 | 4.0977 |
| Tb927.9.6210 | 23.2524 | 9.5186 | 2.5070 | 41.9119 | 15.7061 | 10.3187 | -0.9896 | 0.3630 |
| Tb927.11.10780 | 179.3756 | 142.7787 | 175.4927 | 392.6484 | 296.8767 | 295.2735 | -0.9898 | 3.8737 |
| Tb927.9.6560 | 79.7225 | 7.1389 | 80.2252 | 141.5446 | 101.6279 | 86.1214 | -0.9911 | 0.6363 |
| Tb927.10.8850 | 16.6089 | 33.3150 | 35.0985 | 52.9414 | 58.5130 | 61.1184 | -0.9916 | 1.1456 |
| Tb927.6.1440 | 59.7919 | 57.1115 | 32.5915 | 80.8826 | 125.3411 | 89.2964 | -0.9936 | 1.4156 |
| Tb927.11.15980 | 445.1173 | 437.8547 | 376.0558 | 877.2089 | 855.8302 | 774.2993 | -0.9968 | 10.5206 |
| Tb927.4.2310 | 3.3218 | 2.3796 | 45.1267 | 23.8971 | 45.5786 | 33.3373 | -0.9975 | 0.3568 |
| Tb927.11.5510 | 43.1830 | 21.4168 | 35.0985 | 61.3973 | 76.0669 | 58.3403 | -0.9983 | 1.2164 |
| Tb927.6.4070 | 109.6184 | 149.9176 | 70.1971 | 258.0891 | 189.3975 | 212.7239 | -0.9987 | 2.1488 |
| Tb927.11.5560 | 56.4701 | 14.2779 | 32.5915 | 60.6620 | 66.8280 | 73.8184 | -1.0000 | 0.9666 |
| Tb927.8.5180 | 109.6184 | 80.9079 | 40.1126 | 137.1328 | 146.2826 | 172.6398 | -1.0016 | 1.6498 |
| Tb927.11.16200 | 49.8266 | 30.9354 | 5.0141 | 48.8972 | 57.5891 | 62.3091 | -1.0058 | 0.6684 |
| Tb927.11.12760 | 46.5048 | 54.7318 | 57.6619 | 88.6032 | 101.9359 | 130.9681 | -1.0082 | 1.8071 |
| Tb927.8.6100 | 3.3218 | 2.3796 | 45.1267 | 43.0149 | 25.8689 | 34.9248 | -1.0102 | 0.3686 |
| Tb927.2.2520 | 96.3314 | 19.0372 | 50.1408 | 126.1034 | 99.4722 | 101.2026 | -1.0107 | 0.9763 |
| Tb927.7.3850 | 33.2177 | 2.3796 | 10.0282 | 30.1472 | 36.9556 | 21.0343 | -1.0113 | 0.4581 |
| Tb927.6.2310 | 6.6435 | 9.5186 | 17.5493 | 25.0001 | 21.2495 | 23.0186 | -1.0119 | 0.6045 |
| Tb927.10.6570 | 46.5048 | 85.6672 | 122.8449 | 188.9712 | 159.5250 | 174.2273 | -1.0152 | 1.9325 |
| Tb927.8.4150 | 202.6280 | 76.1486 | 77.7182 | 228.3096 | 211.8788 | 270.6674 | -1.0170 | 1.5685 |
| Tb927.10.13100 | 73.0790 | 54.7318 | 32.5915 | 112.8680 | 109.3270 | 98.0276 | -1.0192 | 1.7307 |
| Tb927.3.5510 | 302.2811 | 318.8724 | 290.8165 | 613.9727 | 572.5039 | 665.9529 | -1.0211 | 9.2689 |
| Tb927.11.17016 | 33.2177 | 28.5557 | 25.0704 | 67.2796 | 42.4989 | 65.4840 | -1.0212 | 1.1360 |

| | | | | | | | | |
|---|---|---|---|---|---|---|---|---|
| Tb927.3.2380 | 112.9402 | 114.2230 | 170.4786 | 269.8539 | 291.3333 | 252.4112 | -1.0264 | 3.8400 |
| Tb927.4.4750 | 136.1926 | 88.0469 | 77.7182 | 195.9566 | 215.5743 | 194.4678 | -1.0266 | 2.9837 |
| Tb927.1.1030 | 59.7919 | 64.2504 | 80.2252 | 141.5446 | 129.9605 | 147.2399 | -1.0275 | 2.7171 |
| Tb927.11.715 | 13.2871 | 14.2779 | 82.7323 | 77.5738 | 76.0669 | 73.8184 | -1.0286 | 0.6525 |
| Tb927.5.2110 | 69.7572 | 33.3150 | 17.5493 | 80.1473 | 70.5236 | 89.6933 | -1.0299 | 1.0409 |
| Tb927.9.15630 | 49.8266 | 40.4540 | 42.6197 | 90.0738 | 78.8386 | 100.8057 | -1.0300 | 1.8306 |
| Tb927.10.12230 | 36.5395 | 69.0097 | 102.7886 | 156.2505 | 143.8189 | 132.1587 | -1.0310 | 1.7554 |
| Tb927.4.3790 | 93.0096 | 45.2133 | 57.6619 | 129.7799 | 159.8330 | 103.9807 | -1.0313 | 1.7037 |
| Tb927.8.6740 | 9.9653 | 30.9354 | 20.0563 | 48.5296 | 36.3397 | 43.2592 | -1.0332 | 0.8819 |
| Tb927.1.3310 | 680.9630 | 925.6818 | 611.7174 | 1537.1376 | 1598.9457 | 1419.6148 | -1.0354 | 8.0060 |
| Tb927.11.1350 | 23.2524 | 11.8982 | 52.6478 | 58.4561 | 63.7484 | 58.3403 | -1.0354 | 0.8819 |
| Tb927.8.5140 | 202.6280 | 154.6769 | 117.8308 | 338.9717 | 302.1121 | 323.4515 | -1.0359 | 4.1760 |
| Tb927.3.3270 | 186.0192 | 195.1309 | 145.4082 | 327.2070 | 332.9084 | 419.4948 | -1.0374 | 4.6007 |
| Tb927.10.7980 | 69.7572 | 78.5283 | 97.7745 | 221.3243 | 133.3481 | 153.9867 | -1.0403 | 2.1449 |
| Tb927.10.4560 | 49.8266 | 38.0743 | 17.5493 | 62.5002 | 79.1466 | 72.2309 | -1.0443 | 1.2358 |
| Tb927.5.3190 | 29.8959 | 11.8982 | 20.0563 | 37.8678 | 58.5130 | 28.5749 | -1.0468 | 0.7835 |
| Tb927.9.9280 | 69.7572 | 92.8061 | 80.2252 | 146.6917 | 169.6878 | 189.3084 | -1.0479 | 2.9831 |
| Tb927.9.2881 | 3.3218 | 9.5186 | 12.5352 | 25.3677 | 19.7097 | 8.7312 | -1.0482 | 0.4415 |
| Tb927.8.4980 | 16.6089 | 38.0743 | 45.1267 | 64.3385 | 71.7555 | 75.4059 | -1.0510 | 1.3252 |
| Tb927.11.2260 | 149.4797 | 71.3893 | 90.2534 | 270.5892 | 154.2896 | 212.3271 | -1.0516 | 1.8884 |
| Tb927.8.4100 | 3.3218 | 4.7593 | 10.0282 | 13.9706 | 14.7822 | 9.5250 | -1.0522 | 0.4124 |
| Tb927.7.3900 | 19.9306 | 26.1761 | 30.0845 | 63.9708 | 44.9626 | 50.7997 | -1.0523 | 1.1726 |
| Tb927.6.1190 | 292.3158 | 233.2052 | 223.1264 | 532.7224 | 486.2741 | 523.0786 | -1.0529 | 7.9610 |
| Tb927.5.510 | 9.9653 | 7.1389 | 7.5211 | 9.5589 | 18.7858 | 22.2249 | -1.0543 | 0.4802 |
| Tb927.7.7530 | 182.6974 | 249.8627 | 230.6475 | 545.9577 | 534.6244 | 302.8141 | -1.0557 | 3.0038 |
| Tb927.9.8130 | 19.9306 | 23.7964 | 17.5493 | 42.6472 | 32.0282 | 53.1810 | -1.0557 | 0.9593 |
| Tb927.11.12425 | 3.3218 | 40.4540 | 40.1126 | 67.2796 | 42.1910 | 69.4528 | -1.0562 | 0.7042 |
| Tb927.10.8300 | 69.7572 | 71.3893 | 80.2252 | 161.3976 | 162.9126 | 136.9212 | -1.0562 | 3.0721 |
| Tb927.7.7520 | 182.6974 | 264.1406 | 228.1405 | 545.2224 | 547.5588 | 317.8953 | -1.0577 | 3.1359 |
| Tb927.3.5350 | 205.9498 | 209.4087 | 152.9293 | 346.3247 | 356.6216 | 481.8038 | -1.0624 | 4.2463 |
| Tb927.8.3810 | 9.9653 | 21.4168 | 2.5070 | 31.9854 | 13.8584 | 25.7967 | -1.0641 | 0.4802 |
| Tb927.9.13120 | 36.5395 | 23.7964 | 32.5915 | 69.1179 | 61.2847 | 62.3091 | -1.0683 | 1.4951 |
| Tb927.10.7360 | 66.4354 | 38.0743 | 82.7323 | 147.7946 | 89.3094 | 154.3836 | -1.0689 | 1.5502 |
| Tb927.3.3370 | 109.6184 | 71.3893 | 27.5774 | 152.5741 | 116.7181 | 162.7179 | -1.0698 | 1.3252 |
| Tb927.10.14810 | 36.5395 | 33.3150 | 50.1408 | 96.6915 | 86.2297 | 69.8497 | -1.0717 | 1.6766 |
| Tb927.10.8160 | 232.5240 | 218.9273 | 240.6757 | 498.5311 | 418.8302 | 537.3661 | -1.0720 | 6.9164 |
| Tb927.10.4740 | 59.7919 | 57.1115 | 52.6478 | 97.4268 | 145.6667 | 112.3151 | -1.0722 | 2.1240 |
| Tb927.11.9960 | 69.7572 | 40.4540 | 32.5915 | 92.2797 | 109.3270 | 92.4714 | -1.0727 | 1.7372 |
| Tb927.11.9140 | 19.9306 | 30.9354 | 17.5493 | 68.0149 | 45.5786 | 31.3530 | -1.0728 | 0.8953 |
| Tb927.4.2520 | 6.6435 | 47.5929 | 55.1548 | 115.0739 | 59.7449 | 59.9278 | -1.0735 | 0.7648 |
| Tb927.6.3330 | 179.3756 | 187.9919 | 260.7320 | 414.3396 | 450.5504 | 463.1508 | -1.0737 | 6.1173 |
| Tb927.11.10460 | 156.1232 | 118.9822 | 190.5349 | 332.3541 | 348.3066 | 298.8454 | -1.0757 | 4.6124 |
| Tb927.9.1420 | 29.8959 | 14.2779 | 32.5915 | 58.4561 | 55.4334 | 46.0373 | -1.0758 | 1.1404 |
| Tb927.8.2920 | 26.5742 | 21.4168 | 27.5774 | 65.4414 | 53.8936 | 39.2904 | -1.0759 | 1.1384 |
| Tb927.9.1540 | 3.3218 | 59.4911 | 7.5211 | 62.5002 | 43.4228 | 45.6404 | -1.0767 | 0.4858 |
| Tb927.10.300 | 36.5395 | 30.9354 | 5.0141 | 51.8384 | 49.8901 | 48.8154 | -1.0773 | 0.8006 |
| Tb927.5.2620 | 49.8266 | 33.3150 | 50.1408 | 87.5003 | 101.3199 | 90.0902 | -1.0775 | 1.9832 |
| Tb927.2.4650 | 96.3314 | 83.2876 | 87.7463 | 216.5449 | 177.0789 | 170.6554 | -1.0835 | 3.5399 |
| Tb927.8.2410 | 23.2524 | 42.8336 | 67.6900 | 104.4121 | 89.0014 | 95.2495 | -1.0836 | 1.5663 |
| Tb927.8.820 | 129.5491 | 116.6026 | 77.7182 | 208.4566 | 230.3566 | 242.8863 | -1.0844 | 3.6887 |
| Tb927.10.700 | 59.7919 | 23.7964 | 25.0704 | 70.2208 | 87.4616 | 67.0715 | -1.0892 | 1.2716 |
| Tb927.7.5900 | 96.3314 | 47.5929 | 107.8027 | 202.2066 | 162.2967 | 167.4804 | -1.0899 | 2.2460 |
| Tb927.9.11700 | 36.5395 | 2.3796 | 17.5493 | 51.8384 | 22.7893 | 42.0685 | -1.0901 | 0.5433 |
| Tb927.11.710 | 295.6376 | 333.1503 | 315.8868 | 676.1052 | 782.2269 | 558.0035 | -1.0914 | 7.1121 |
| Tb927.11.2245 | 39.8612 | 23.7964 | 70.1971 | 82.3532 | 137.0437 | 65.8809 | -1.0918 | 1.0939 |
| Tb927.8.1320 | 166.0885 | 95.1858 | 75.2112 | 229.4125 | 250.0662 | 226.6145 | -1.0920 | 2.7531 |
| Tb927.11.8320 | 195.9845 | 152.2973 | 65.1830 | 311.7658 | 302.4200 | 260.3487 | -1.0926 | 2.1069 |
| Tb927.11.15000 | 99.6531 | 104.7044 | 75.2112 | 201.1036 | 173.6913 | 221.0583 | -1.0939 | 3.5380 |
| Tb927.1.4970 | 23.2524 | 9.5186 | 30.0845 | 31.6178 | 46.8104 | 54.7685 | -1.0953 | 0.8726 |
| Tb927.6.170 | 33.2177 | 64.2504 | 57.6619 | 150.0005 | 118.8739 | 67.0715 | -1.0984 | 1.3633 |
| Tb927.9.12300 | 6.6435 | 64.2504 | 2.5070 | 47.0590 | 54.2016 | 58.7372 | -1.1001 | 0.4581 |
| Tb927.7.6100 | 33.2177 | 14.2779 | 10.0282 | 44.1178 | 35.4158 | 39.6873 | -1.1009 | 0.8819 |
| Tb927.10.12440 | 6.6435 | 2.3796 | 7.5211 | 11.0294 | 13.5504 | 10.3187 | -1.1016 | 0.4200 |
| Tb927.11.15610 | 39.8612 | 2.3796 | 2.5070 | 15.0736 | 36.3397 | 40.8779 | -1.1022 | 0.3795 |
| Tb927.2.5710 | 16.6089 | 23.7964 | 40.1126 | 65.0738 | 56.0493 | 54.7685 | -1.1039 | 1.2708 |
| Tb927.5.140 | 23.2524 | 28.5557 | 22.5633 | 60.2943 | 56.9732 | 43.2592 | -1.1044 | 1.2850 |
| Tb927.3.4930 | 36.5395 | 80.9079 | 2.5070 | 80.8826 | 79.1466 | 99.2183 | -1.1061 | 0.6071 |
| Tb927.11.17860 | 3.3218 | 28.5557 | 7.5211 | 37.1325 | 24.0211 | 26.5905 | -1.1067 | 0.5684 |
| Tb927.1.720 | 13.2871 | 59.4911 | 57.6619 | 87.5003 | 120.1057 | 80.9621 | -1.1150 | 1.1866 |
| Tb927.11.6460 | 102.9749 | 64.2504 | 77.7182 | 195.2213 | 164.7604 | 164.3054 | -1.1166 | 3.2639 |
| Tb927.7.4990 | 33.2177 | 23.7964 | 25.0704 | 76.8385 | 39.1113 | 60.7216 | -1.1189 | 1.1637 |
| Tb927.7.3280 | 139.5144 | 78.5283 | 45.1267 | 197.4271 | 214.6505 | 151.2086 | -1.1197 | 1.7753 |
| Tb927.11.1060 | 9.9653 | 16.6575 | 10.0282 | 31.9854 | 35.7237 | 12.6999 | -1.1209 | 0.6187 |
| Tb927.8.7070 | 235.8457 | 104.7044 | 243.1827 | 461.7663 | 363.7047 | 438.1478 | -1.1218 | 2.8635 |

| | | | | | | | | |
|---|---|---|---|---|---|---|---|---|
| Tb927.1.1300 | 39.8612 | 14.2779 | 7.5211 | 37.1325 | 37.2636 | 55.1653 | -1.1220 | 0.7695 |
| Tb927.8.6680 | 16.6089 | 19.0372 | 10.0282 | 24.2648 | 26.7928 | 48.4185 | -1.1241 | 0.7740 |
| Tb927.3.4600 | 63.1136 | 16.6575 | 40.1126 | 79.0444 | 96.7005 | 79.7715 | -1.1264 | 1.3053 |
| Tb927.10.6550 | 13.2871 | 9.5186 | 7.5211 | 13.2353 | 15.3982 | 36.9092 | -1.1293 | 0.5488 |
| Tb927.8.3990 | 73.0790 | 80.9079 | 157.9434 | 193.0154 | 241.7512 | 253.2050 | -1.1309 | 2.4868 |
| Tb927.7.6400 | 119.5837 | 64.2504 | 112.8167 | 229.0449 | 229.7407 | 184.5460 | -1.1310 | 3.1100 |
| Tb927.8.8310 | 9.9653 | 23.7964 | 12.5352 | 41.1766 | 33.8760 | 28.5749 | -1.1323 | 0.8773 |
| Tb927.10.2240 | 19.9306 | 9.5186 | 25.0704 | 30.5148 | 51.4299 | 36.5123 | -1.1324 | 0.8960 |
| Tb927.9.5800 | 49.8266 | 33.3150 | 27.5774 | 72.4267 | 84.9979 | 81.3590 | -1.1347 | 1.8132 |
| Tb927.4.4540 | 46.5048 | 99.9451 | 90.2534 | 175.0006 | 180.7745 | 175.4179 | -1.1406 | 2.9867 |
| Tb927.11.2220 | 49.8266 | 14.2779 | 17.5493 | 46.3237 | 53.8936 | 74.2153 | -1.1412 | 0.9765 |
| Tb927.6.1640 | 6.6435 | 9.5186 | 15.0422 | 37.5001 | 23.0973 | 9.1281 | -1.1419 | 0.5267 |
| Tb927.1.3910 | 93.0096 | 35.6947 | 70.1971 | 118.3828 | 150.9020 | 163.5117 | -1.1445 | 1.9816 |
| Tb927.11.8040 | 46.5048 | 21.4168 | 20.0563 | 68.7502 | 54.2016 | 66.2778 | -1.1446 | 1.3338 |
| Tb927.9.5890 | 9.9653 | 4.7593 | 30.0845 | 23.1618 | 40.9591 | 35.7186 | -1.1455 | 0.6453 |
| Tb927.7.5650 | 142.8361 | 14.2779 | 55.1548 | 132.7210 | 149.6702 | 180.1803 | -1.1463 | 0.8869 |
| Tb927.6.2540 | 53.1483 | 95.1858 | 200.5631 | 289.3392 | 255.6096 | 238.5207 | -1.1542 | 1.7735 |
| Tb927.3.3170 | 16.6089 | 23.7964 | 42.6197 | 75.3679 | 76.3749 | 35.7186 | -1.1577 | 1.0269 |
| Tb927.4.1280 | 23.2524 | 49.9725 | 5.0141 | 51.8384 | 63.1325 | 61.5153 | -1.1630 | 0.8072 |
| Tb927.11.10870 | 116.2620 | 54.7318 | 35.0985 | 125.0004 | 161.3728 | 166.6867 | -1.1643 | 1.6681 |
| Tb927.9.14400 | 3.3218 | 9.5186 | 5.0141 | 9.5589 | 15.7061 | 15.8749 | -1.1650 | 0.4820 |
| Tb927.9.9580 | 146.1579 | 197.5105 | 117.8308 | 348.1630 | 323.6695 | 370.6794 | -1.1703 | 5.2499 |
| Tb927.5.2060 | 129.5491 | 140.3990 | 205.5772 | 412.1338 | 343.6871 | 322.2609 | -1.1732 | 4.9210 |
| Tb927.8.3190 | 76.4007 | 71.3893 | 80.2252 | 194.8536 | 171.5356 | 148.0336 | -1.1752 | 3.6927 |
| Tb927.8.2010 | 53.1483 | 52.3522 | 2.5070 | 86.3974 | 67.4440 | 88.8996 | -1.1792 | 0.7469 |
| Tb927.10.15640 | 46.5048 | 52.3522 | 122.8449 | 201.4713 | 143.8189 | 161.1304 | -1.1793 | 1.8785 |
| Tb927.10.6650 | 39.8612 | 45.2133 | 35.0985 | 94.4856 | 75.7590 | 102.7901 | -1.1809 | 2.1429 |
| Tb927.11.1960 | 49.8266 | 2.3796 | 45.1267 | 102.5739 | 42.1910 | 73.4215 | -1.1823 | 0.6544 |
| Tb927.10.15860 | 9.9653 | 19.0372 | 40.1126 | 53.3090 | 51.7378 | 55.5622 | -1.1847 | 1.1356 |
| Tb927.11.9070 | 49.8266 | 61.8708 | 35.0985 | 111.7651 | 125.0331 | 97.2339 | -1.1850 | 2.3779 |
| Tb927.10.3900 | 162.7668 | 99.9451 | 223.1264 | 360.6630 | 400.9683 | 345.6764 | -1.1912 | 3.7335 |
| Tb927.11.6830 | 79.7225 | 23.7964 | 17.5493 | 107.7210 | 89.0014 | 72.2309 | -1.1914 | 1.0794 |
| Tb927.1.3820 | 66.4354 | 40.4540 | 17.5493 | 81.6179 | 116.7181 | 80.9621 | -1.1955 | 1.3930 |
| Tb927.10.7780 | 39.8612 | 57.1115 | 70.1971 | 127.2063 | 108.7111 | 152.0024 | -1.1961 | 2.5627 |
| Tb927.10.810 | 83.0443 | 49.9725 | 60.1689 | 139.7064 | 165.6843 | 130.9681 | -1.1973 | 3.0315 |
| Tb927.11.8030 | 69.7572 | 130.8805 | 85.2393 | 197.7948 | 226.9690 | 240.9019 | -1.2016 | 3.6715 |
| Tb927.8.8230 | 46.5048 | 33.3150 | 57.6619 | 107.3533 | 97.3164 | 111.1244 | -1.2038 | 2.4938 |
| Tb927.6.3460 | 3.3218 | 2.3796 | 20.0563 | 20.9560 | 16.9380 | 22.6218 | -1.2042 | 0.5200 |
| Tb927.8.8250 | 46.5048 | 35.6947 | 55.1548 | 107.3533 | 98.5483 | 109.9338 | -1.2049 | 2.6349 |
| Tb927.8.7190 | 122.9055 | 54.7318 | 102.7886 | 248.8979 | 187.2417 | 203.1990 | -1.2064 | 2.9048 |
| Tb927.2.4930 | 36.5395 | 28.5557 | 10.0282 | 59.9267 | 42.8069 | 67.8653 | -1.2069 | 1.1436 |
| Tb927.10.9900 | 1016.4619 | 782.9032 | 965.2098 | 2192.2869 | 2109.5490 | 2062.1522 | -1.2073 | 20.8426 |
| Tb927.8.6600 | 99.6531 | 23.7964 | 62.6760 | 140.8093 | 143.5109 | 137.3181 | -1.2076 | 1.6593 |
| Tb927.8.2100 | 36.5395 | 33.3150 | 25.0704 | 56.6178 | 113.0226 | 48.8154 | -1.2116 | 1.2489 |
| Tb927.6.3410 | 176.0539 | 164.1955 | 205.5772 | 405.1484 | 428.6850 | 432.1947 | -1.2129 | 9.4322 |
| Tb927.11.16170 | 9.9653 | 42.8336 | 12.5352 | 73.1620 | 32.9521 | 48.8154 | -1.2138 | 0.8317 |
| Tb927.11.4960 | 129.5491 | 71.3893 | 80.2252 | 239.7067 | 196.1727 | 205.9771 | -1.2141 | 3.7037 |
| Tb927.11.1330 | 9.9653 | 47.5929 | 17.5493 | 63.2355 | 57.8971 | 58.3403 | -1.2178 | 1.0951 |
| Tb927.6.3230 | 152.8015 | 33.3150 | 47.6337 | 194.8536 | 141.3552 | 199.6271 | -1.2229 | 1.3252 |
| Tb927.3.2570 | 19.9306 | 2.3796 | 10.0282 | 27.9413 | 29.8724 | 14.6843 | -1.2244 | 0.6077 |
| Tb927.4.4970 | 29.8959 | 33.3150 | 52.6478 | 100.3680 | 89.9253 | 83.3433 | -1.2264 | 2.2069 |
| Tb927.6.1920 | 362.0730 | 199.8902 | 275.7742 | 636.0316 | 607.3037 | 702.4652 | -1.2280 | 6.6481 |
| Tb927.11.13470 | 69.7572 | 71.3893 | 65.1830 | 166.5447 | 156.4454 | 160.7336 | -1.2296 | 4.3744 |
| Tb927.11.13290 | 36.5395 | 30.9354 | 32.5915 | 105.8827 | 52.3538 | 75.8027 | -1.2311 | 1.5732 |
| Tb927.10.10270 | 23.2524 | 16.6575 | 40.1126 | 62.5002 | 59.1290 | 67.0715 | -1.2333 | 1.5508 |
| Tb927.8.7330 | 66.4354 | 28.5557 | 10.0282 | 73.5297 | 78.8386 | 88.1058 | -1.2336 | 1.1072 |
| Tb927.8.5000 | 33.2177 | 42.8336 | 22.5633 | 77.2061 | 68.0599 | 87.3121 | -1.2339 | 1.9019 |
| Tb927.7.4010 | 26.5742 | 2.3796 | 20.0563 | 64.7061 | 32.0282 | 16.2718 | -1.2359 | 0.5878 |
| Tb927.9.1340 | 59.7919 | 14.2779 | 20.0563 | 80.1473 | 49.2741 | 86.1214 | -1.2384 | 1.0747 |
| Tb927.6.2610 | 53.1483 | 59.4911 | 102.7886 | 195.5889 | 169.3798 | 147.6368 | -1.2386 | 2.9650 |
| Tb927.11.5520 | 13.2871 | 42.8336 | 15.0422 | 58.8237 | 56.0493 | 57.1497 | -1.2397 | 1.2239 |
| Tb927.11.1010 | 66.4354 | 26.1761 | 15.0422 | 81.6179 | 61.2847 | 105.1713 | -1.2419 | 1.1797 |
| Tb927.11.2520 | 13.2871 | 14.2779 | 25.0704 | 29.7795 | 46.1945 | 50.0060 | -1.2454 | 1.1004 |
| Tb927.3.4560 | 501.5874 | 647.2634 | 636.7878 | 1394.1224 | 1398.7696 | 1464.8583 | -1.2458 | 20.0950 |
| Tb927.8.8280 | 43.1830 | 19.0372 | 52.6478 | 78.6767 | 93.0049 | 100.4089 | -1.2567 | 1.8363 |
| Tb927.3.5270 | 16.6089 | 16.6575 | 12.5352 | 18.0148 | 34.1839 | 57.1497 | -1.2585 | 0.8346 |
| Tb927.9.8330 | 6.6435 | 42.8336 | 157.9434 | 177.9418 | 144.4348 | 178.5929 | -1.2598 | 0.8054 |
| Tb927.10.3200 | 19.9306 | 52.3522 | 87.7463 | 116.1769 | 144.4348 | 129.7775 | -1.2611 | 1.7513 |
| Tb927.1.1920 | 308.9247 | 544.9387 | 343.4643 | 938.9738 | 956.5342 | 992.5794 | -1.2624 | 7.4845 |
| Tb927.11.1790 | 6.6435 | 2.3796 | 7.5211 | 14.3383 | 12.0106 | 12.6999 | -1.2629 | 0.5317 |
| Tb927.8.2280 | 23.2524 | 14.2779 | 7.5211 | 34.1913 | 35.7237 | 35.3217 | -1.2647 | 1.0571 |
| Tb927.3.2910 | 16.6089 | 4.7593 | 15.0422 | 38.6031 | 34.1839 | 13.0968 | -1.2664 | 0.6895 |
| Tb927.11.12190 | 53.1483 | 42.8336 | 30.0845 | 82.3532 | 110.5588 | 106.7588 | -1.2668 | 2.3740 |
| Tb927.5.3700 | 36.5395 | 26.1761 | 110.3097 | 163.2359 | 88.3855 | 167.4804 | -1.2681 | 1.2579 |

| | | | | | | | | |
|---|---|---|---|---|---|---|---|---|
| Tb927.6.4280 | 3.3218 | 16.6575 | 17.5493 | 30.8825 | 22.7893 | 40.0842 | -1.2700 | 0.8372 |
| Tb927.10.12920 | 9.9653 | 35.6947 | 5.0141 | 51.4708 | 38.1875 | 35.7186 | -1.2775 | 0.8140 |
| Tb927.9.9390 | 13.2871 | 16.6575 | 2.5070 | 28.3089 | 24.9450 | 25.0030 | -1.2784 | 0.7786 |
| Tb927.6.1600 | 16.6089 | 7.1389 | 27.5774 | 34.5589 | 52.9697 | 36.5123 | -1.2789 | 1.0138 |
| Tb927.11.6790 | 481.6568 | 563.9758 | 358.5065 | 1147.4304 | 1178.5758 | 1084.2571 | -1.2801 | 11.5028 |
| Tb927.7.3310 | 116.2620 | 64.2504 | 37.6056 | 130.8828 | 227.8929 | 163.5117 | -1.2825 | 1.9585 |
| Tb927.8.3940 | 29.8959 | 45.2133 | 22.5633 | 96.3239 | 72.3714 | 70.6434 | -1.2831 | 1.8995 |
| Tb927.11.11040 | 142.8361 | 69.0097 | 102.7886 | 289.7069 | 202.9479 | 263.9206 | -1.2843 | 3.5848 |
| Tb927.9.1365 | 9.9653 | 9.5186 | 2.5070 | 21.6913 | 15.7061 | 15.4780 | -1.2878 | 0.6373 |
| Tb927.11.14200 | 102.9749 | 11.8982 | 57.6619 | 161.7653 | 137.0437 | 115.8869 | -1.2896 | 1.1806 |
| Tb927.8.8140 | 66.4354 | 90.4265 | 117.8308 | 182.7212 | 268.5440 | 227.0114 | -1.2907 | 3.8259 |
| Tb927.2.5850 | 59.7919 | 7.1389 | 87.7463 | 112.8680 | 137.3517 | 126.2056 | -1.2907 | 1.0382 |
| Tb927.7.3420 | 149.4797 | 69.0097 | 82.7323 | 254.7803 | 240.2114 | 231.7738 | -1.2972 | 3.8437 |
| Tb927.11.4880 | 16.6089 | 21.4168 | 12.5352 | 33.4560 | 33.2600 | 58.3403 | -1.3007 | 1.1307 |
| Tb927.10.10640 | 33.2177 | 47.5929 | 65.1830 | 128.6769 | 129.6526 | 106.7588 | -1.3025 | 2.9161 |
| Tb927.3.4310 | 3.3218 | 7.1389 | 7.5211 | 15.8089 | 16.3221 | 13.4937 | -1.3067 | 0.6263 |
| Tb927.9.12340 | 69.7572 | 59.4911 | 45.1267 | 139.3387 | 149.3622 | 138.5087 | -1.3072 | 3.9105 |
| Tb927.10.1300 | 26.5742 | 49.9725 | 27.5774 | 105.1474 | 77.6068 | 78.5809 | -1.3076 | 2.0548 |
| Tb927.6.510 | 36.5395 | 71.3893 | 47.6337 | 110.6621 | 156.7533 | 124.2213 | -1.3115 | 2.7347 |
| Tb927.8.5740 | 49.8266 | 49.9725 | 35.0985 | 116.5445 | 94.8527 | 122.2369 | -1.3116 | 2.9366 |
| Tb927.11.6840 | 73.0790 | 92.8061 | 30.0845 | 174.2653 | 141.6631 | 171.4491 | -1.3161 | 2.4195 |
| Tb927.11.164 | 69.7572 | 61.8708 | 32.5915 | 111.7651 | 152.7498 | 140.4930 | -1.3172 | 2.7635 |
| Tb927.10.4070 | 96.3314 | 118.9822 | 82.7323 | 282.7216 | 206.9514 | 258.3643 | -1.3232 | 5.0680 |
| Tb927.3.5740 | 13.2871 | 30.9354 | 22.5633 | 50.3678 | 41.8830 | 78.5809 | -1.3252 | 1.3514 |
| Tb927.8.4175 | 6.6435 | 9.5186 | 125.3519 | 130.5152 | 116.1022 | 112.7119 | -1.3333 | 0.6774 |
| Tb927.11.18680 | 9.9653 | 7.1389 | 65.1830 | 68.0149 | 72.0634 | 69.8497 | -1.3349 | 0.8444 |
| Tb927.1.630 | 19.9306 | 26.1761 | 17.5493 | 55.5149 | 54.8175 | 51.1966 | -1.3356 | 1.7531 |
| Tb927.9.11640 | 66.4354 | 104.7044 | 55.1548 | 166.5447 | 216.8062 | 192.0865 | -1.3364 | 3.7434 |
| Tb927.9.12240 | 63.1136 | 19.0372 | 17.5493 | 75.3679 | 73.9112 | 94.8527 | -1.3393 | 1.4423 |
| Tb927.6.610 | 106.2967 | 66.6301 | 67.6900 | 196.6918 | 197.7125 | 204.3896 | -1.3393 | 5.0465 |
| Tb927.10.7500 | 199.3062 | 142.7787 | 255.7179 | 508.8253 | 560.1853 | 441.7197 | -1.3398 | 6.6097 |
| Tb927.2.3305 | 3.3218 | 4.7593 | 7.5211 | 10.6618 | 18.7858 | 10.7156 | -1.3409 | 0.5578 |
| Tb927.11.15130 | 73.0790 | 42.8336 | 50.1408 | 148.1623 | 131.1924 | 134.1431 | -1.3414 | 3.6848 |
| Tb927.10.7170 | 49.8266 | 30.9354 | 77.7182 | 152.5741 | 128.4207 | 120.6494 | -1.3426 | 2.6332 |
| Tb927.2.5260 | 39.8612 | 23.7964 | 87.7463 | 89.7062 | 149.9782 | 145.6524 | -1.3434 | 1.6510 |
| Tb927.1.5000 | 66.4354 | 152.2973 | 67.6900 | 248.8979 | 218.9619 | 268.2862 | -1.3456 | 3.1902 |
| Tb927.3.4180 | 159.4450 | 111.8433 | 75.2112 | 320.9570 | 290.1015 | 261.1424 | -1.3504 | 4.7167 |
| Tb927.9.2840 | 6.6435 | 7.1389 | 5.0141 | 19.4854 | 18.7858 | 9.5250 | -1.3508 | 0.6283 |
| Tb927.8.8260 | 36.5395 | 35.6947 | 57.6619 | 108.0886 | 112.4066 | 113.9026 | -1.3554 | 3.1889 |
| Tb927.3.5600 | 69.7572 | 61.8708 | 55.1548 | 159.5594 | 140.7393 | 175.4179 | -1.3567 | 4.4317 |
| Tb927.11.8185 | 29.8959 | 35.6947 | 35.0985 | 82.3532 | 81.6103 | 96.0433 | -1.3589 | 2.7178 |
| Tb927.11.13190 | 19.9306 | 14.2779 | 7.5211 | 38.6031 | 33.5680 | 32.5436 | -1.3595 | 1.1750 |
| Tb927.8.3520 | 36.5395 | 47.5929 | 127.8590 | 195.9566 | 181.0825 | 173.4335 | -1.3619 | 2.1310 |
| Tb927.5.4500 | 53.1483 | 49.9725 | 22.5633 | 99.6327 | 113.0226 | 107.1557 | -1.3626 | 2.6245 |
| Tb927.11.14490 | 53.1483 | 16.6575 | 27.5774 | 88.9709 | 55.1254 | 100.4089 | -1.3642 | 1.5535 |
| Tb927.11.6150 | 16.6089 | 9.5186 | 32.5915 | 43.0149 | 34.4919 | 74.2153 | -1.3649 | 1.0981 |
| Tb927.10.14010 | 23.2524 | 40.4540 | 37.6056 | 89.3385 | 87.4616 | 89.6933 | -1.3694 | 2.7324 |
| Tb927.6.2210 | 53.1483 | 21.4168 | 22.5633 | 81.6179 | 86.8457 | 75.0090 | -1.3711 | 2.0060 |
| Tb927.9.9290 | 33.2177 | 128.5008 | 100.2815 | 204.7801 | 237.4397 | 247.6488 | -1.3729 | 2.6067 |
| Tb927.10.15600 | 23.2524 | 9.5186 | 37.6056 | 61.0296 | 83.7660 | 36.9092 | -1.3744 | 1.1768 |
| Tb927.11.2500 | 6.6435 | 7.1389 | 10.0282 | 18.3824 | 9.5469 | 34.5280 | -1.3791 | 0.6582 |
| Tb927.8.4500 | 33.2177 | 16.6575 | 50.1408 | 95.2209 | 73.2953 | 90.8839 | -1.3796 | 1.9733 |
| Tb927.4.2130 | 149.4797 | 49.9725 | 30.0845 | 245.5891 | 146.5906 | 196.0553 | -1.3823 | 1.5853 |
| Tb927.11.15270 | 36.5395 | 19.0372 | 27.5774 | 100.0003 | 68.0599 | 45.6404 | -1.3833 | 1.5758 |
| Tb927.10.14360 | 9.9653 | 11.8982 | 40.1126 | 55.8825 | 62.2086 | 46.4341 | -1.3848 | 1.2377 |
| Tb927.5.1640 | 6.6435 | 23.7964 | 17.5493 | 39.7060 | 50.5060 | 39.2904 | -1.3870 | 1.3139 |
| Tb927.11.7800 | 102.9749 | 61.8708 | 135.3801 | 261.0303 | 263.3087 | 258.7612 | -1.3881 | 4.7730 |
| Tb927.4.4640 | 6.6435 | 2.3796 | 2.5070 | 12.5000 | 12.6265 | 3.9687 | -1.3968 | 0.4317 |
| Tb927.7.2580 | 126.2273 | 173.7141 | 172.9857 | 406.2514 | 451.7822 | 399.2543 | -1.3973 | 10.2347 |
| Tb927.10.9870 | 126.2273 | 59.4911 | 55.1548 | 225.0008 | 204.4877 | 192.4834 | -1.3986 | 3.5635 |
| Tb927.10.8840 | 255.7763 | 157.0566 | 335.9432 | 696.6936 | 668.8964 | 610.7876 | -1.4029 | 6.3790 |
| Tb927.9.8740 | 46.5048 | 61.8708 | 20.0563 | 130.8828 | 112.4066 | 96.4401 | -1.4039 | 2.2858 |
| Tb927.7.490 | 69.7572 | 45.2133 | 65.1830 | 137.5005 | 198.3284 | 136.9212 | -1.4050 | 3.5547 |
| Tb927.11.10120 | 116.2620 | 95.1858 | 40.1126 | 230.8831 | 209.4151 | 221.4551 | -1.4114 | 3.4337 |
| Tb927.6.520 | 23.2524 | 40.4540 | 45.1267 | 103.6768 | 103.4757 | 87.7089 | -1.4117 | 2.8890 |
| Tb927.1.2400 | 16.6089 | 21.4168 | 32.5915 | 68.7502 | 60.6688 | 61.5153 | -1.4144 | 2.0565 |
| Tb927.4.2190 | 46.5048 | 116.6026 | 47.6337 | 163.9711 | 220.5018 | 185.7366 | -1.4176 | 2.7854 |
| Tb927.7.2360 | 6.6435 | 23.7964 | 27.5774 | 61.3973 | 53.2777 | 45.2435 | -1.4180 | 1.5015 |
| Tb927.10.9790 | 13.2871 | 16.6575 | 27.5774 | 49.6325 | 59.4369 | 46.8310 | -1.4188 | 1.6819 |
| Tb927.10.5880 | 56.4701 | 71.3893 | 47.6337 | 213.6037 | 139.5074 | 117.4744 | -1.4193 | 3.0002 |
| Tb927.6.560 | 33.2177 | 23.7964 | 10.0282 | 63.9708 | 53.8936 | 57.5466 | -1.4198 | 1.6938 |
| Tb927.11.6930 | 13.2871 | 114.2230 | 132.8730 | 254.7803 | 221.1177 | 229.3926 | -1.4202 | 1.5348 |
| Tb927.10.4570 | 39.8612 | 23.7964 | 20.0563 | 72.0591 | 79.4545 | 67.4684 | -1.4213 | 2.2728 |
| Tb927.9.8380 | 33.2177 | 2.3796 | 27.5774 | 41.9119 | 68.9838 | 54.7685 | -1.4243 | 1.0101 |

| | | | | | | | | |
|---|---|---|---|---|---|---|---|---|
| Tb927.6.2270 | 9.9653 | 7.1389 | 7.5211 | 24.6324 | 18.4778 | 22.2249 | -1.4260 | 0.9072 |
| Tb927.11.7280 | 16.6089 | 14.2779 | 22.5633 | 32.3531 | 69.2918 | 42.4654 | -1.4306 | 1.3345 |
| Tb927.5.2910 | 19.9306 | 14.2779 | 20.0563 | 57.3531 | 47.4264 | 40.4810 | -1.4315 | 1.6568 |
| Tb927.10.12880 | 43.1830 | 16.6575 | 60.1689 | 119.4857 | 99.7801 | 102.3932 | -1.4320 | 2.1806 |
| Tb927.9.3550 | 79.7225 | 90.4265 | 50.1408 | 209.5595 | 159.5250 | 224.6301 | -1.4321 | 4.2082 |
| Tb927.10.280 | 46.5048 | 47.5929 | 27.5774 | 134.5593 | 83.4581 | 109.1401 | -1.4333 | 2.6624 |
| Tb927.11.1370 | 16.6089 | 14.2779 | 35.0985 | 75.3679 | 75.1431 | 28.9717 | -1.4357 | 1.2167 |
| Tb927.11.1800 | 6.6435 | 11.8982 | 10.0282 | 27.9413 | 28.9486 | 21.8280 | -1.4360 | 1.0347 |
| Tb927.9.13340 | 93.0096 | 109.4637 | 122.8449 | 320.5893 | 308.5793 | 256.7768 | -1.4364 | 7.6450 |
| Tb927.9.2310 | 19.9306 | 38.0743 | 15.0422 | 62.8679 | 74.5271 | 64.2934 | -1.4465 | 1.9536 |
| Tb927.5.3910 | 49.8266 | 42.8336 | 17.5493 | 68.7502 | 123.1853 | 105.1713 | -1.4483 | 2.0033 |
| Tb927.2.2120 | 66.4354 | 35.6947 | 17.5493 | 99.6327 | 122.8774 | 96.4401 | -1.4505 | 2.1378 |
| Tb927.7.4060 | 79.7225 | 118.9822 | 35.0985 | 193.7507 | 269.7759 | 177.7991 | -1.4539 | 2.6279 |
| Tb927.6.1080 | 122.9055 | 28.5557 | 100.2815 | 250.0009 | 246.6786 | 187.3241 | -1.4595 | 2.3582 |
| Tb927.5.4350 | 89.6878 | 28.5557 | 22.5633 | 114.3386 | 164.4524 | 100.8057 | -1.4680 | 1.7399 |
| Tb927.11.11090 | 43.1830 | 80.9079 | 70.1971 | 177.2065 | 186.6258 | 183.7522 | -1.4691 | 5.2560 |
| Tb927.10.4450 | 39.8612 | 49.9725 | 57.6619 | 161.0300 | 129.0366 | 123.0306 | -1.4724 | 4.0859 |
| Tb927.7.3970 | 169.4103 | 295.0760 | 112.8167 | 541.9136 | 525.0775 | 541.7317 | -1.4729 | 4.8696 |
| Tb927.1.2580 | 36.5395 | 111.8433 | 135.3801 | 260.2950 | 300.2643 | 242.8863 | -1.4801 | 3.1902 |
| Tb927.8.7720 | 66.4354 | 40.4540 | 55.1548 | 195.5889 | 145.0507 | 107.9495 | -1.4842 | 3.1849 |
| Tb927.11.1810 | 139.5144 | 185.6123 | 137.8871 | 416.1779 | 481.3467 | 409.5730 | -1.4896 | 10.8203 |
| Tb927.8.1430 | 36.5395 | 19.0372 | 17.5493 | 66.5443 | 65.2882 | 68.2622 | -1.4927 | 2.2507 |
| Tb927.8.4970 | 29.8959 | 19.0372 | 32.5915 | 74.2650 | 67.7519 | 86.1214 | -1.4955 | 2.5472 |
| Tb927.8.4535 | 3.3218 | 2.3796 | 10.0282 | 12.8677 | 13.5504 | 18.6530 | -1.4980 | 0.6603 |
| Tb927.7.7130 | 156.1232 | 145.1583 | 75.2112 | 311.0305 | 368.0162 | 377.4262 | -1.4985 | 5.9754 |
| Tb927.8.720 | 102.9749 | 42.8336 | 117.8308 | 240.4420 | 285.7900 | 213.1208 | -1.4986 | 3.6779 |
| Tb927.4.1350 | 46.5048 | 23.7964 | 2.5070 | 68.7502 | 48.9662 | 84.5340 | -1.5094 | 1.0861 |
| Tb927.10.12860 | 39.8612 | 80.9079 | 42.6197 | 199.2654 | 124.4172 | 147.6368 | -1.5099 | 3.1849 |
| Tb927.11.7570 | 23.2524 | 73.7690 | 60.1689 | 137.1328 | 182.0063 | 138.5087 | -1.5105 | 3.0691 |
| Tb927.11.14595 | 86.3660 | 54.7318 | 198.0560 | 340.4423 | 296.5687 | 335.3577 | -1.5155 | 2.9831 |
| Tb927.8.1780 | 176.0539 | 199.8902 | 203.0701 | 627.2080 | 538.3199 | 497.6788 | -1.5167 | 13.6533 |
| Tb927.11.14420 | 249.1328 | 452.1325 | 601.6892 | 1246.3278 | 1301.7611 | 1202.9221 | -1.5180 | 7.1754 |
| Tb927.2.5040 | 3.3218 | 2.3796 | 2.5070 | 14.7059 | 3.3876 | 5.1593 | -1.5183 | 0.4027 |
| Tb927.8.5350 | 43.1830 | 23.7964 | 57.6619 | 141.1770 | 66.5201 | 149.2243 | -1.5219 | 2.0696 |
| Tb927.10.3680 | 19.9306 | 23.7964 | 7.5211 | 53.3090 | 58.8210 | 34.5280 | -1.5242 | 1.4715 |
| Tb927.9.6320 | 83.0443 | 49.9725 | 82.7323 | 175.0006 | 222.0416 | 218.2802 | -1.5254 | 5.3755 |
| Tb927.11.13750 | 245.8110 | 249.8627 | 290.8165 | 746.3261 | 732.6448 | 795.7304 | -1.5284 | 21.9464 |
| Tb927.7.5910 | 49.8266 | 83.2876 | 97.7745 | 212.8684 | 202.6399 | 260.7456 | -1.5285 | 5.4231 |
| Tb927.6.1810 | 13.2871 | 21.4168 | 20.0563 | 50.7355 | 61.5927 | 48.4185 | -1.5311 | 1.9965 |
| Tb927.11.2600 | 99.6531 | 78.5283 | 7.5211 | 240.8096 | 155.5215 | 136.1274 | -1.5312 | 1.3427 |
| Tb927.10.3480 | 6.6435 | 19.0372 | 37.6056 | 61.7649 | 55.1254 | 71.4371 | -1.5334 | 1.6572 |
| Tb927.8.2730 | 116.2620 | 73.7690 | 147.9153 | 333.4570 | 341.2234 | 302.0204 | -1.5362 | 6.8295 |
| Tb927.9.7270 | 29.8959 | 7.1389 | 5.0141 | 35.6619 | 54.2016 | 26.5905 | -1.5386 | 0.9914 |
| Tb927.10.14150 | 66.4354 | 47.5929 | 12.5352 | 119.4857 | 116.7181 | 126.6025 | -1.5448 | 2.2107 |
| Tb927.11.14080 | 142.8361 | 171.3344 | 120.3378 | 437.1338 | 421.9098 | 412.7479 | -1.5462 | 12.6376 |
| Tb927.10.13170 | 3.3218 | 9.5186 | 2.5070 | 24.6324 | 11.0867 | 10.3187 | -1.5490 | 0.6339 |
| Tb927.9.10830 | 23.2524 | 19.0372 | 15.0422 | 55.8825 | 49.2741 | 60.7216 | -1.5492 | 2.1299 |
| Tb927.10.1630 | 9.9653 | 11.8982 | 77.7182 | 121.6916 | 72.9873 | 100.4089 | -1.5498 | 1.1535 |
| Tb927.4.1570 | 19.9306 | 4.7593 | 12.5352 | 33.4560 | 50.8140 | 21.4311 | -1.5528 | 1.0693 |
| Tb927.6.4550 | 43.1830 | 7.1389 | 57.6619 | 109.5592 | 129.6526 | 75.0090 | -1.5538 | 1.5265 |
| Tb927.6.4820 | 16.6089 | 28.5557 | 20.0563 | 76.1032 | 73.6032 | 44.8467 | -1.5580 | 2.0106 |
| Tb927.10.14930 | 83.0443 | 49.9725 | 85.2393 | 229.0449 | 176.7710 | 233.7582 | -1.5625 | 5.4130 |
| Tb927.8.2490 | 33.2177 | 49.9725 | 20.0563 | 120.5886 | 69.9077 | 116.2838 | -1.5638 | 2.3923 |
| Tb927.8.5010 | 23.2524 | 16.6575 | 37.6056 | 76.4708 | 78.2227 | 75.8027 | -1.5699 | 2.6530 |
| Tb927.9.16060 | 3.3218 | 9.5186 | 22.5633 | 37.5001 | 30.7963 | 40.4810 | -1.5735 | 1.2140 |
| Tb927.10.5150 | 255.7763 | 161.8158 | 145.4082 | 583.8255 | 557.1057 | 521.4911 | -1.5806 | 10.4477 |
| Tb927.10.2750 | 6.6435 | 11.8982 | 32.5915 | 48.5296 | 54.8175 | 53.5779 | -1.5830 | 1.5655 |
| Tb927.3.3610 | 49.8266 | 78.5283 | 22.5633 | 140.8093 | 177.6949 | 136.9212 | -1.5887 | 2.9677 |
| Tb927.9.11520 | 39.8612 | 30.9354 | 45.1267 | 107.3533 | 113.6385 | 126.6025 | -1.5893 | 4.2414 |
| Tb927.5.760 | 9.9653 | 23.7964 | 20.0563 | 69.8532 | 41.5751 | 55.1653 | -1.5946 | 1.8413 |
| Tb927.8.6370 | 69.7572 | 126.1212 | 7.5211 | 228.6773 | 205.7195 | 181.7678 | -1.5970 | 1.4345 |
| Tb927.2.2940 | 39.8612 | 26.1761 | 110.3097 | 191.1771 | 168.4560 | 178.9897 | -1.6027 | 2.4697 |
| Tb927.11.3980 | 3.3218 | 9.5186 | 55.1548 | 78.3091 | 52.3538 | 81.3590 | -1.6148 | 1.0537 |
| Tb927.7.5780 | 43.1830 | 30.9354 | 2.5070 | 77.9414 | 55.4334 | 98.4245 | -1.6223 | 1.3090 |
| Tb927.11.1980 | 285.6723 | 276.0388 | 275.7742 | 825.3705 | 957.1501 | 798.5085 | -1.6257 | 22.9884 |
| Tb927.11.9880 | 33.2177 | 116.6026 | 82.7323 | 219.8537 | 264.8485 | 247.2519 | -1.6269 | 4.0798 |
| Tb927.3.2690 | 3.3218 | 11.8982 | 5.0141 | 25.0001 | 25.2530 | 14.2874 | -1.6274 | 0.9071 |
| Tb927.11.7230 | 19.9306 | 9.5186 | 12.5352 | 39.3384 | 35.7237 | 51.5935 | -1.6293 | 1.6656 |
| Tb927.11.10250 | 29.8959 | 26.1761 | 10.0282 | 63.6032 | 91.1572 | 48.0216 | -1.6382 | 1.9037 |
| Tb927.10.7940 | 36.5395 | 7.1389 | 5.0141 | 61.0296 | 43.7308 | 40.0842 | -1.6439 | 1.1772 |
| Tb927.10.3320 | 6.6435 | 16.6575 | 15.0422 | 53.3090 | 25.8689 | 44.8467 | -1.6559 | 1.4440 |
| Tb927.8.3450 | 39.8612 | 2.3796 | 10.0282 | 56.6178 | 62.8245 | 38.4967 | -1.6606 | 1.0850 |
| Tb927.11.10440 | 39.8612 | 116.6026 | 27.5774 | 191.1771 | 191.8612 | 206.7708 | -1.6631 | 2.6555 |
| Tb927.9.4620 | 112.9402 | 52.3522 | 72.7041 | 252.5744 | 261.7689 | 224.6301 | -1.6636 | 6.4074 |

| | | | | | | | | |
|---|---|---|---|---|---|---|---|---|
| Tb927.3.4710 | 76.4007 | 128.5008 | 87.7463 | 300.3687 | 284.8661 | 354.0107 | -1.6655 | 8.4224 |
| Tb927.11.4550 | 99.6531 | 30.9354 | 87.7463 | 235.6626 | 216.1903 | 231.3770 | -1.6668 | 4.1753 |
| Tb927.3.2960 | 3.3218 | 9.5186 | 2.5070 | 15.0736 | 21.8654 | 13.0968 | -1.6678 | 0.7924 |
| Tb927.8.4180 | 26.5742 | 47.5929 | 25.0704 | 103.6768 | 99.1642 | 117.4744 | -1.6701 | 3.7515 |
| Tb927.11.12340 | 29.8959 | 64.2504 | 50.1408 | 149.6329 | 177.6949 | 141.6837 | -1.6721 | 4.9094 |
| Tb927.6.4770 | 69.7572 | 14.2779 | 67.6900 | 158.0888 | 174.6152 | 144.4618 | -1.6736 | 2.6341 |
| Tb927.9.920 | 9.9653 | 9.5186 | 2.5070 | 16.1765 | 31.1043 | 21.8280 | -1.6760 | 0.9820 |
| Tb927.11.10810 | 79.7225 | 88.0469 | 40.1126 | 259.1921 | 201.7160 | 202.0084 | -1.6786 | 5.3755 |
| Tb927.11.320 | 59.7919 | 38.0743 | 2.5070 | 118.7504 | 84.9979 | 112.3151 | -1.6791 | 1.4149 |
| Tb927.2.4150 | 3.3218 | 4.7593 | 7.5211 | 25.0001 | 13.5504 | 12.6999 | -1.6889 | 0.8247 |
| Tb927.7.1620 | 109.6184 | 90.4265 | 172.9857 | 369.1189 | 422.5257 | 418.3042 | -1.6941 | 8.9393 |
| Tb927.1.2710 | 89.6878 | 42.8336 | 97.7745 | 232.7214 | 229.7407 | 278.2080 | -1.6985 | 5.8339 |
| Tb927.11.12045 | 23.2524 | 52.3522 | 10.0282 | 93.7503 | 83.7660 | 104.3776 | -1.7014 | 2.1848 |
| Tb927.10.11880 | 9.9653 | 26.1761 | 47.6337 | 95.9562 | 82.5342 | 102.3932 | -1.7078 | 2.6054 |
| Tb927.10.12240 | 16.6089 | 2.3796 | 10.0282 | 28.3089 | 31.1043 | 31.3530 | -1.7107 | 1.2528 |
| Tb927.7.4800 | 19.9306 | 11.8982 | 12.5352 | 62.1326 | 47.4264 | 32.9405 | -1.7121 | 1.7875 |
| Tb927.6.3990 | 33.2177 | 28.5557 | 17.5493 | 90.0738 | 85.6138 | 81.7558 | -1.7177 | 3.5380 |
| Tb927.11.5270 | 19.9306 | 66.6301 | 20.0563 | 139.7064 | 130.2685 | 88.5027 | -1.7229 | 2.3920 |
| Tb927.7.4280 | 6.6435 | 9.5186 | 2.5070 | 22.7942 | 16.9380 | 22.2249 | -1.7269 | 1.0069 |
| Tb927.7.5580 | 36.5395 | 69.0097 | 52.6478 | 188.6036 | 175.8471 | 171.0523 | -1.7327 | 6.5540 |
| Tb927.8.2260 | 9.9653 | 9.5186 | 12.5352 | 36.7648 | 26.7928 | 43.2592 | -1.7330 | 1.5805 |
| Tb927.11.10075 | 6.6435 | 4.7593 | 20.0563 | 21.6913 | 28.3326 | 56.3560 | -1.7405 | 1.1224 |
| Tb927.3.4160 | 63.1136 | 78.5283 | 65.1830 | 222.0596 | 256.2255 | 218.2802 | -1.7440 | 9.0523 |
| Tb927.8.3770 | 6.6435 | 28.5557 | 32.5915 | 50.3678 | 87.7696 | 95.6464 | -1.7447 | 2.0457 |
| Tb927.10.13430 | 96.3314 | 202.2698 | 47.6337 | 370.5895 | 394.8090 | 406.7948 | -1.7522 | 3.7677 |
| Tb927.10.12420 | 49.8266 | 4.7593 | 15.0422 | 97.4268 | 72.0634 | 56.3560 | -1.7534 | 1.4720 |
| Tb927.11.5040 | 6.6435 | 49.9725 | 62.6760 | 142.6475 | 112.4066 | 157.1617 | -1.7542 | 2.3376 |
| Tb927.7.7280 | 3.3218 | 14.2779 | 42.6197 | 62.5002 | 101.3199 | 44.0529 | -1.7555 | 1.3606 |
| Tb927.7.7350 | 13.2871 | 47.5929 | 25.0704 | 96.6915 | 87.4616 | 115.4900 | -1.7606 | 3.0132 |
| Tb927.10.2080 | 29.8959 | 23.7964 | 17.5493 | 86.7650 | 87.1536 | 64.2934 | -1.7621 | 3.1860 |
| Tb927.3.4400 | 29.8959 | 54.7318 | 145.4082 | 242.2802 | 231.2805 | 321.4671 | -1.7732 | 3.0038 |
| Tb927.11.16920 | 661.0324 | 661.5413 | 621.7455 | 2224.2723 | 2203.7858 | 2214.1546 | -1.7734 | 72.2454 |
| Tb927.1.1380 | 83.0443 | 66.6301 | 142.9012 | 330.5158 | 349.8464 | 332.5796 | -1.7869 | 8.1189 |
| Tb927.10.12810 | 3.3218 | 4.7593 | 25.0704 | 39.7060 | 31.7202 | 46.0373 | -1.7886 | 1.2645 |
| Tb927.7.1790 | 59.7919 | 28.5557 | 115.3238 | 244.1185 | 228.2008 | 232.5676 | -1.7904 | 3.8410 |
| Tb927.10.12930 | 16.6089 | 16.6575 | 12.5352 | 31.2501 | 72.6794 | 54.7685 | -1.7987 | 1.8868 |
| Tb927.11.9850 | 23.2524 | 54.7318 | 77.7182 | 173.8977 | 160.4489 | 219.0739 | -1.7998 | 4.4635 |
| Tb927.10.10140 | 176.0539 | 114.2230 | 60.1689 | 413.2367 | 353.2340 | 438.5447 | -1.8006 | 6.2193 |
| Tb927.9.12170 | 39.8612 | 54.7318 | 5.0141 | 109.5592 | 106.2474 | 130.9681 | -1.8031 | 2.0595 |
| Tb927.11.11435 | 36.5395 | 4.7593 | 100.2815 | 181.6183 | 164.1445 | 151.2086 | -1.8098 | 1.5720 |
| Tb927.10.13513 | 99.6531 | 54.7318 | 67.6900 | 244.1185 | 267.9281 | 254.7925 | -1.8161 | 9.1882 |
| Tb927.7.1690 | 129.5491 | 73.7690 | 195.5490 | 491.5458 | 486.5821 | 425.0510 | -1.8167 | 7.2211 |
| Tb927.7.260 | 16.6089 | 23.7964 | 2.5070 | 41.9119 | 32.9521 | 76.5965 | -1.8206 | 1.3879 |
| Tb927.10.13960 | 39.8612 | 21.4168 | 12.5352 | 81.2503 | 73.9112 | 99.2183 | -1.8295 | 3.0142 |
| Tb927.7.1140 | 3.3218 | 11.8982 | 42.6197 | 76.4708 | 71.1395 | 63.4997 | -1.8310 | 1.6754 |
| Tb927.10.16140 | 13.2871 | 9.5186 | 45.1267 | 70.2208 | 94.2368 | 80.9621 | -1.8365 | 2.1782 |
| Tb927.5.4100 | 19.9306 | 7.1389 | 2.5070 | 40.4413 | 20.3256 | 40.0842 | -1.8397 | 1.2163 |
| Tb927.6.4380 | 6.6435 | 9.5186 | 42.6197 | 59.1914 | 89.0014 | 67.0715 | -1.8447 | 1.7555 |
| Tb927.10.690 | 13.2871 | 45.2133 | 22.5633 | 95.5886 | 120.1057 | 84.5340 | -1.8503 | 3.1743 |
| Tb927.7.3440 | 6.6435 | 4.7593 | 5.0141 | 23.1618 | 17.5539 | 17.8593 | -1.8555 | 1.1010 |
| Tb927.7.4070 | 86.3660 | 66.6301 | 30.0845 | 202.9419 | 256.5335 | 194.0709 | -1.8575 | 5.4064 |
| Tb927.11.7780 | 9.9653 | 7.1389 | 30.0845 | 44.4854 | 61.2847 | 67.4684 | -1.8592 | 1.9460 |
| Tb927.11.7470 | 46.5048 | 19.0372 | 35.0985 | 122.4269 | 114.2544 | 121.4431 | -1.8664 | 4.7875 |
| Tb927.7.1020 | 119.5837 | 35.6947 | 45.1267 | 284.9274 | 207.8753 | 223.4395 | -1.8719 | 4.1046 |
| Tb927.6.3120 | 79.7225 | 138.0194 | 80.2252 | 436.0309 | 376.3312 | 289.7173 | -1.8743 | 8.2542 |
| Tb927.9.12930 | 29.8959 | 4.7593 | 5.0141 | 45.2207 | 41.5751 | 50.4029 | -1.8768 | 1.5033 |
| Tb927.9.2100 | 49.8266 | 2.3796 | 40.1126 | 135.2946 | 93.3129 | 108.3463 | -1.8957 | 1.8246 |
| Tb927.4.3910 | 26.5742 | 2.3796 | 2.5070 | 39.7060 | 19.7097 | 51.1966 | -1.8985 | 0.9992 |
| Tb927.10.13670 | 106.2967 | 97.5654 | 37.6056 | 288.9716 | 323.9775 | 282.9705 | -1.9054 | 6.6673 |
| Tb927.6.1530 | 66.4354 | 21.4168 | 107.8027 | 248.5303 | 235.5920 | 246.4581 | -1.9055 | 3.8415 |
| Tb927.11.13250 | 119.5837 | 168.9548 | 132.8730 | 538.9724 | 507.2156 | 548.4785 | -1.9065 | 20.5998 |
| Tb927.9.2010 | 49.8266 | 2.3796 | 42.6197 | 121.3239 | 129.6526 | 99.2183 | -1.9113 | 1.8920 |
| Tb927.6.480 | 6.6435 | 26.1761 | 32.5915 | 75.3679 | 128.7287 | 48.4185 | -1.9137 | 2.0699 |
| Tb927.11.2060 | 43.1830 | 49.9725 | 37.6056 | 170.9565 | 182.0063 | 142.8743 | -1.9207 | 7.1897 |
| Tb927.6.4880 | 3.3218 | 4.7593 | 2.5070 | 12.1324 | 16.0141 | 12.3031 | -1.9238 | 0.8544 |
| Tb927.10.3810 | 16.6089 | 11.8982 | 5.0141 | 45.9560 | 26.7928 | 53.1810 | -1.9428 | 1.7505 |
| Tb927.11.12040 | 6.6435 | 7.1389 | 22.5633 | 55.5149 | 44.3467 | 43.6560 | -1.9536 | 2.0520 |
| Tb927.11.12070 | 112.9402 | 111.8433 | 62.6760 | 325.7364 | 420.9859 | 372.2669 | -1.9698 | 11.1618 |
| Tb927.11.14460 | 93.0096 | 49.9725 | 55.1548 | 222.4272 | 307.6554 | 232.5676 | -1.9730 | 7.9390 |
| Tb927.2.5120 | 23.2524 | 33.3150 | 17.5493 | 102.2062 | 68.9838 | 123.8244 | -1.9834 | 3.6360 |
| Tb927.10.13360 | 9.9653 | 16.6575 | 12.5352 | 73.1620 | 59.1290 | 25.0030 | -1.9885 | 1.8734 |
| Tb927.3.4640 | 69.7572 | 176.0937 | 107.8027 | 396.3249 | 599.2967 | 425.8447 | -1.9895 | 7.6958 |
| Tb927.11.9250 | 19.9306 | 9.5186 | 12.5352 | 47.4266 | 36.3397 | 79.3746 | -1.9909 | 2.1415 |
| Tb927.6.1210 | 9.9653 | 2.3796 | 17.5493 | 34.1913 | 49.8901 | 34.1311 | -1.9948 | 1.6735 |

| | | | | | | | | |
|---|---|---|---|---|---|---|---|---|
| Tb927.5.2170 | 16.6089 | 14.2779 | 2.5070 | 45.9560 | 33.2600 | 51.9904 | -2.0056 | 1.8678 |
| Tb927.11.12210 | 66.4354 | 88.0469 | 115.3238 | 400.0014 | 385.5701 | 328.2140 | -2.0285 | 13.6203 |
| Tb927.6.600 | 39.8612 | 69.0097 | 50.1408 | 217.6478 | 185.3939 | 262.7299 | -2.0446 | 8.3109 |
| Tb927.3.1440 | 282.3505 | 171.3344 | 218.1123 | 906.6207 | 925.1219 | 913.9986 | -2.0484 | 26.9764 |
| Tb927.11.2050 | 43.1830 | 47.5929 | 25.0704 | 158.0888 | 173.0754 | 148.4305 | -2.0558 | 7.3129 |
| Tb927.9.4895 | 96.3314 | 38.0743 | 30.0845 | 233.8243 | 213.7266 | 217.0895 | -2.0568 | 5.6384 |
| Tb927.5.3550 | 19.9306 | 2.3796 | 2.5070 | 12.8677 | 42.4989 | 42.0685 | -2.0624 | 1.0704 |
| Tb927.10.4250 | 16.6089 | 7.1389 | 2.5070 | 31.9854 | 40.3432 | 31.7498 | -2.0631 | 1.7063 |
| Tb927.5.3530 | 16.6089 | 23.7964 | 20.0563 | 103.3092 | 69.5997 | 83.3433 | -2.0661 | 4.0804 |
| Tb927.8.4350 | 9.9653 | 9.5186 | 30.0845 | 75.7356 | 66.2121 | 69.0559 | -2.0663 | 3.0205 |
| Tb927.9.13150 | 19.9306 | 16.6575 | 5.0141 | 51.1031 | 42.1910 | 77.7871 | -2.0672 | 2.3086 |
| Tb927.11.5870 | 33.2177 | 35.6947 | 40.1126 | 176.8388 | 146.5906 | 136.1274 | -2.0690 | 7.3711 |
| Tb927.10.12030 | 23.2524 | 40.4540 | 20.0563 | 153.6770 | 85.6138 | 118.2682 | -2.0768 | 4.2649 |
| Tb927.11.13510 | 16.6089 | 23.7964 | 2.5070 | 67.2796 | 57.5891 | 56.3560 | -2.0809 | 2.3838 |
| Tb927.8.2610 | 63.1136 | 64.2504 | 45.1267 | 258.4568 | 232.2044 | 239.7113 | -2.0881 | 12.0683 |
| Tb927.10.15870 | 6.6435 | 21.4168 | 5.0141 | 52.2061 | 46.5025 | 46.4341 | -2.0904 | 2.2181 |
| Tb927.8.6500 | 59.7919 | 78.5283 | 155.4364 | 413.2367 | 464.4087 | 406.0011 | -2.1117 | 9.4732 |
| Tb927.10.10800 | 112.9402 | 104.7044 | 87.7463 | 453.6780 | 423.7576 | 438.1478 | -2.1154 | 22.0810 |
| Tb927.10.4420 | 26.5742 | 7.1389 | 5.0141 | 61.0296 | 47.1184 | 50.4029 | -2.1174 | 2.2226 |
| Tb927.7.7360 | 23.2524 | 49.9725 | 65.1830 | 178.3094 | 230.0486 | 207.5646 | -2.1206 | 7.4967 |
| Tb927.8.8330 | 9.9653 | 16.6575 | 10.0282 | 63.6032 | 51.7378 | 46.4341 | -2.1208 | 2.8707 |
| Tb927.9.15530 | 29.8959 | 4.7593 | 7.5211 | 43.0149 | 60.9767 | 69.4528 | -2.1218 | 2.0824 |
| Tb927.11.2420 | 6.6435 | 2.3796 | 30.0845 | 64.3385 | 65.2882 | 42.8623 | -2.1225 | 1.7461 |
| Tb927.4.5030 | 9.9653 | 19.0372 | 2.5070 | 38.6031 | 33.5680 | 66.6747 | -2.1251 | 1.8066 |
| Tb927.10.11150 | 96.3314 | 102.3247 | 77.7182 | 415.4426 | 391.4214 | 398.0636 | -2.1262 | 20.3466 |
| Tb927.9.15420 | 36.5395 | 21.4168 | 7.5211 | 95.2209 | 90.8492 | 94.4558 | -2.1488 | 3.9224 |
| Tb927.4.3980 | 162.7668 | 247.4831 | 383.5769 | 1207.7247 | 1242.9401 | 1096.9570 | -2.1495 | 15.0537 |
| Tb927.3.960 | 59.7919 | 78.5283 | 42.6197 | 281.9863 | 233.4362 | 300.0360 | -2.1671 | 10.9582 |
| Tb927.10.11440 | 13.2871 | 28.5557 | 30.0845 | 89.3385 | 139.8154 | 101.5995 | -2.1671 | 4.7256 |
| Tb927.10.6320 | 6.6435 | 40.4540 | 27.5774 | 117.2798 | 112.4066 | 119.8557 | -2.1697 | 4.5148 |
| Tb927.6.2330 | 6.6435 | 7.1389 | 2.5070 | 24.2648 | 23.7132 | 24.6061 | -2.1700 | 1.5167 |
| Tb927.4.3760 | 159.4450 | 128.5008 | 208.0842 | 701.8406 | 714.1670 | 826.6865 | -2.1768 | 23.6240 |
| Tb927.3.1480 | 49.8266 | 57.1115 | 70.1971 | 286.3980 | 234.9760 | 298.0516 | -2.1977 | 12.7681 |
| Tb927.10.8950 | 3.3218 | 2.3796 | 15.0422 | 43.3825 | 25.2530 | 28.5749 | -2.1988 | 1.5426 |
| Tb927.4.1880 | 19.9306 | 30.9354 | 12.5352 | 121.3239 | 95.1607 | 77.7871 | -2.2041 | 4.3272 |
| Tb927.7.2750 | 116.2620 | 9.5186 | 22.5633 | 202.5742 | 185.3939 | 284.1611 | -2.2142 | 2.3553 |
| Tb927.7.3520 | 29.8959 | 11.8982 | 40.1126 | 134.9269 | 132.1163 | 109.5370 | -2.2157 | 5.2560 |
| Tb927.8.5120 | 9.9653 | 16.6575 | 25.0704 | 104.4121 | 74.8351 | 66.2778 | -2.2162 | 3.8280 |
| Tb927.9.2470 | 43.1830 | 4.7593 | 37.6056 | 136.0299 | 111.7907 | 142.0805 | -2.2224 | 3.4797 |
| Tb927.10.13240 | 19.9306 | 21.4168 | 55.1548 | 146.6917 | 156.7533 | 155.1773 | -2.2269 | 6.0731 |
| Tb927.11.9180 | 176.0539 | 118.9822 | 117.8308 | 654.7816 | 589.4419 | 669.9217 | -2.2338 | 25.6328 |
| Tb927.9.9820 | 16.6089 | 4.7593 | 37.6056 | 121.3239 | 62.5166 | 96.0433 | -2.2451 | 2.6878 |
| Tb927.5.2510 | 195.9845 | 47.5929 | 97.7745 | 535.6636 | 481.3467 | 575.8627 | -2.2458 | 6.9405 |
| Tb927.11.420 | 3.3218 | 2.3796 | 15.0422 | 31.6178 | 23.4052 | 47.2279 | -2.2713 | 1.5979 |
| Tb927.4.2820 | 39.8612 | 11.8982 | 50.1408 | 174.6329 | 176.4630 | 138.5087 | -2.2827 | 5.5264 |
| Tb927.6.2820 | 76.4007 | 19.0372 | 5.0141 | 144.1181 | 157.3693 | 173.8304 | -2.2887 | 2.5984 |
| Tb927.7.1470 | 26.5742 | 28.5557 | 10.0282 | 91.9121 | 111.4827 | 112.3151 | -2.2897 | 5.2321 |
| Tb927.11.3870 | 6.6435 | 9.5186 | 10.0282 | 34.9266 | 48.6582 | 46.8310 | -2.2939 | 2.6094 |
| Tb927.11.2540 | 33.2177 | 73.7690 | 85.2393 | 313.6040 | 370.4799 | 282.1767 | -2.2988 | 11.1906 |
| Tb927.8.5280 | 16.6089 | 7.1389 | 5.0141 | 34.9266 | 56.6653 | 44.0529 | -2.3039 | 2.4131 |
| Tb927.9.9380 | 6.6435 | 7.1389 | 2.5070 | 29.0442 | 23.0973 | 27.7811 | -2.3086 | 1.7111 |
| Tb927.7.3110 | 3.3218 | 2.3796 | 2.5070 | 12.8677 | 16.0141 | 11.5093 | -2.3226 | 1.0069 |
| Tb927.3.2260 | 6.6435 | 9.5186 | 10.0282 | 41.1766 | 49.5821 | 42.8623 | -2.3285 | 2.7981 |
| Tb927.8.4210 | 69.7572 | 178.4734 | 110.3097 | 607.3550 | 591.9056 | 634.6000 | -2.3311 | 15.0055 |
| Tb927.11.4320 | 33.2177 | 54.7318 | 10.0282 | 158.8241 | 161.9887 | 178.5929 | -2.3434 | 5.3612 |
| Tb927.11.590 | 9.9653 | 11.8982 | 10.0282 | 47.4266 | 72.9873 | 42.0685 | -2.3435 | 2.9665 |
| Tb927.11.13130 | 53.1483 | 76.1486 | 67.6900 | 363.9718 | 345.8428 | 302.4172 | -2.3439 | 17.4966 |
| Tb927.6.860 | 3.3218 | 21.4168 | 12.5352 | 69.1179 | 52.6617 | 77.3902 | -2.3509 | 3.2450 |
| Tb927.11.4260 | 6.6435 | 9.5186 | 15.0422 | 35.2942 | 65.2882 | 61.9122 | -2.3536 | 2.7908 |
| Tb927.10.480 | 3.3218 | 11.8982 | 5.0141 | 35.6619 | 32.3362 | 39.6873 | -2.3549 | 2.1782 |
| Tb927.11.7370 | 63.1136 | 49.9725 | 30.0845 | 263.2362 | 204.1797 | 271.8580 | -2.3909 | 10.9170 |
| Tb927.5.3450 | 26.5742 | 47.5929 | 92.7604 | 325.0011 | 285.4820 | 291.7017 | -2.4064 | 9.3466 |
| Tb927.11.11360 | 93.0096 | 80.9079 | 60.1689 | 396.6925 | 419.1381 | 416.7167 | -2.4121 | 22.8599 |
| Tb927.10.8560 | 9.9653 | 28.5557 | 25.0704 | 123.8975 | 119.1818 | 109.1401 | -2.4198 | 6.6097 |
| Tb927.9.13860 | 19.9306 | 7.1389 | 15.0422 | 73.1620 | 66.2121 | 79.3746 | -2.4223 | 4.3029 |
| Tb927.11.11370 | 53.1483 | 92.8061 | 72.7041 | 390.8102 | 394.8090 | 420.2885 | -2.4373 | 21.2938 |
| Tb927.8.3470 | 33.2177 | 85.6672 | 37.6056 | 330.5158 | 298.4165 | 252.4112 | -2.4653 | 9.9497 |
| Tb927.11.7216 | 13.2871 | 19.0372 | 12.5352 | 89.7062 | 81.9183 | 81.7558 | -2.4827 | 5.4233 |
| Tb927.3.2660 | 53.1483 | 73.7690 | 105.2956 | 506.6194 | 352.6180 | 461.5633 | -2.4890 | 15.5773 |
| Tb927.7.4680 | 16.6089 | 2.3796 | 5.0141 | 53.3090 | 37.5715 | 37.3061 | -2.5195 | 2.3577 |
| Tb927.6.2950 | 23.2524 | 35.6947 | 20.0563 | 196.6918 | 156.7533 | 104.7745 | -2.5235 | 6.5954 |
| Tb927.11.15500 | 66.4354 | 61.8708 | 57.6619 | 359.9277 | 345.8428 | 361.9482 | -2.5278 | 22.9202 |
| Tb927.10.540 | 23.2524 | 4.7593 | 22.5633 | 87.1327 | 97.6244 | 100.4089 | -2.5376 | 4.9970 |
| Tb927.11.3340 | 19.9306 | 14.2779 | 10.0282 | 83.4562 | 73.6032 | 96.4401 | -2.5503 | 5.2498 |

| | | | | | | | | |
|---|---|---|---|---|---|---|---|---|
| Tb927.1.1770 | 49.8266 | 78.5283 | 35.0985 | 348.1630 | 295.9528 | 321.8640 | -2.5506 | 14.8081 |
| Tb927.8.7970 | 6.6435 | 95.1858 | 25.0704 | 209.5595 | 279.0148 | 271.8580 | -2.5519 | 3.7084 |
| Tb927.7.2320 | 59.7919 | 104.7044 | 42.6197 | 394.4866 | 463.4849 | 375.4419 | -2.5607 | 14.3605 |
| Tb927.9.2490 | 39.8612 | 4.7593 | 25.0704 | 140.4417 | 119.4898 | 135.7306 | -2.5628 | 5.1333 |
| Tb927.9.2280 | 13.2871 | 9.5186 | 7.5211 | 67.2796 | 40.3432 | 68.2622 | -2.5629 | 3.4337 |
| Tb927.11.13785 | 23.2524 | 40.4540 | 37.6056 | 222.0596 | 180.7745 | 209.9458 | -2.5663 | 11.9991 |
| Tb927.9.9410 | 6.6435 | 4.7593 | 2.5070 | 30.1472 | 23.4052 | 26.9874 | -2.5738 | 1.9004 |
| Tb927.11.13100 | 13.2871 | 16.6575 | 7.5211 | 102.2062 | 50.5060 | 71.4371 | -2.5801 | 3.8343 |
| Tb927.4.410 | 33.2177 | 71.3893 | 47.6337 | 319.1187 | 301.8041 | 327.8171 | -2.6054 | 17.1454 |
| Tb927.5.1070 | 43.1830 | 11.8982 | 12.5352 | 144.4858 | 127.8048 | 123.4275 | -2.6251 | 6.0909 |
| Tb927.5.1580 | 16.6089 | 83.2876 | 30.0845 | 324.6335 | 251.6061 | 255.5862 | -2.6412 | 7.0935 |
| Tb927.8.6990 | 3.3218 | 2.3796 | 20.0563 | 50.7355 | 55.1254 | 59.5310 | -2.6463 | 2.7994 |
| Tb927.10.9180 | 36.5395 | 19.0372 | 7.5211 | 123.5298 | 132.4242 | 122.6338 | -2.6467 | 6.5805 |
| Tb927.3.1150 | 109.6184 | 118.9822 | 115.3238 | 761.0320 | 651.3425 | 755.6462 | -2.6517 | 40.1681 |
| Tb927.1.670 | 6.6435 | 19.0372 | 37.6056 | 168.3829 | 145.6667 | 96.8370 | -2.6555 | 5.4233 |
| Tb927.5.4380 | 96.3314 | 204.6495 | 175.4927 | 1011.7682 | 1057.8541 | 991.7857 | -2.6598 | 31.5624 |
| Tb927.11.5450 | 3.3218 | 9.5186 | 2.5070 | 44.8531 | 33.5680 | 22.6218 | -2.6752 | 2.0817 |
| Tb927.4.170 | 3.3218 | 38.0743 | 5.0141 | 102.9415 | 121.6455 | 84.9308 | -2.6823 | 3.1464 |
| Tb927.8.6036 | 39.8612 | 16.6575 | 42.6197 | 160.2947 | 262.6927 | 205.1833 | -2.6850 | 8.8920 |
| Tb927.11.1880 | 9.9653 | 9.5186 | 17.5493 | 80.5150 | 71.7555 | 90.8839 | -2.7008 | 5.3430 |
| Tb927.7.5490 | 3.3218 | 2.3796 | 22.5633 | 79.0444 | 57.5891 | 53.5779 | -2.7147 | 2.8567 |
| Tb927.8.6038 | 86.3660 | 9.5186 | 30.0845 | 276.8392 | 236.8238 | 298.0516 | -2.7350 | 5.4130 |
| Tb927.7.4860 | 23.2524 | 33.3150 | 32.5915 | 212.5007 | 169.6878 | 227.0114 | -2.7509 | 12.3238 |
| Tb927.11.8760 | 23.2524 | 14.2779 | 5.0141 | 98.1621 | 129.0366 | 52.7841 | -2.7643 | 4.0054 |
| Tb927.6.3490 | 3.3218 | 23.7964 | 22.5633 | 132.7210 | 120.4137 | 102.3932 | -2.7682 | 6.5616 |
| Tb927.10.660 | 3.3218 | 4.7593 | 2.5070 | 30.1472 | 19.7097 | 23.0186 | -2.7701 | 1.8106 |
| Tb927.3.4990 | 26.5742 | 14.2779 | 2.5070 | 97.4268 | 97.0085 | 88.5027 | -2.7758 | 5.0550 |
| Tb927.5.3210 | 19.9306 | 14.2779 | 5.0141 | 100.7356 | 73.2953 | 86.5183 | -2.7764 | 5.2929 |
| Tb927.10.4440 | 19.9306 | 45.2133 | 10.0282 | 144.4858 | 205.7195 | 176.2116 | -2.7843 | 7.2525 |
| Tb927.11.3400 | 53.1483 | 42.8336 | 115.3238 | 531.6195 | 461.0211 | 475.8507 | -2.7871 | 15.7904 |
| Tb927.8.870 | 39.8612 | 38.0743 | 70.1971 | 356.6189 | 355.3897 | 331.3890 | -2.8039 | 20.4552 |
| Tb927.9.13785 | 3.3218 | 9.5186 | 22.5633 | 97.7945 | 62.8245 | 101.5995 | -2.8349 | 4.5598 |
| Tb927.4.2030 | 16.6089 | 38.0743 | 2.5070 | 101.1033 | 184.7780 | 128.5869 | -2.8408 | 4.3274 |
| Tb927.10.6140 | 6.6435 | 2.3796 | 2.5070 | 24.6324 | 17.5539 | 36.5123 | -2.8452 | 1.8286 |
| Tb927.7.7320 | 16.6089 | 14.2779 | 22.5633 | 109.9268 | 147.8224 | 127.3962 | -2.8470 | 8.4277 |
| Tb927.7.510 | 23.2524 | 161.8158 | 110.3097 | 744.4878 | 678.4433 | 725.0870 | -2.8524 | 3.7373 |
| Tb927.3.5140 | 3.3218 | 16.6575 | 55.1548 | 187.8683 | 200.4841 | 175.8147 | -2.8676 | 5.3466 |
| Tb927.11.4610 | 16.6089 | 19.0372 | 7.5211 | 100.7356 | 110.8668 | 103.1870 | -2.8751 | 7.2277 |
| Tb927.11.5850 | 29.8959 | 19.0372 | 22.5633 | 200.0007 | 201.7160 | 116.2838 | -2.8807 | 8.8016 |
| Tb927.4.3320 | 29.8959 | 30.9354 | 15.0422 | 209.1919 | 155.2135 | 191.6897 | -2.8852 | 11.1798 |
| Tb927.8.595 | 6.6435 | 16.6575 | 2.5070 | 83.0885 | 65.5962 | 48.8154 | -2.9025 | 3.7436 |
| Tb927.3.5570 | 39.8612 | 19.0372 | 37.6056 | 200.0007 | 255.9175 | 252.4112 | -2.9032 | 13.8377 |
| Tb927.6.1650 | 3.3218 | 4.7593 | 2.5070 | 36.0295 | 35.4158 | 9.5250 | -2.9258 | 1.6577 |
| Tb927.10.4240 | 19.9306 | 23.7964 | 5.0141 | 95.9562 | 150.5941 | 123.8244 | -2.9373 | 6.5832 |
| Tb927.10.5990 | 9.9653 | 26.1761 | 27.5774 | 181.9859 | 145.3587 | 185.7366 | -2.9585 | 10.7227 |
| Tb927.1.3940 | 26.5742 | 11.8982 | 27.5774 | 144.8534 | 166.6082 | 196.4521 | -2.9691 | 10.4246 |
| Tb927.9.15060 | 33.2177 | 19.0372 | 17.5493 | 181.9859 | 204.1797 | 150.4149 | -2.9851 | 11.3502 |
| Tb927.11.17015 | 33.2177 | 7.1389 | 22.5633 | 172.7947 | 169.9958 | 140.4930 | -3.0025 | 9.1807 |
| Tb927.10.230 | 23.2524 | 33.3150 | 2.5070 | 203.3095 | 144.1269 | 141.2868 | -3.0519 | 6.5832 |
| Tb927.3.1820 | 116.2620 | 38.0743 | 47.6337 | 622.0609 | 539.5518 | 465.5320 | -3.0533 | 16.0639 |
| Tb927.10.13450 | 63.1136 | 69.0097 | 50.1408 | 499.2664 | 510.2953 | 506.8068 | -3.0577 | 36.2684 |
| Tb927.8.4330 | 96.3314 | 187.9919 | 52.6478 | 1001.4740 | 906.0282 | 936.2234 | -3.0679 | 17.1984 |
| Tb927.1.4400 | 16.6089 | 7.1389 | 17.5493 | 115.4416 | 117.6420 | 106.3620 | -3.0690 | 8.1515 |
| Tb927.9.13920 | 19.9306 | 2.3796 | 5.0141 | 75.3679 | 61.5927 | 77.3902 | -3.0938 | 4.3960 |
| Tb927.6.350 | 23.2524 | 64.2504 | 72.7041 | 510.2959 | 437.0000 | 528.2380 | -3.1585 | 23.6834 |
| Tb927.10.8750 | 13.2871 | 19.0372 | 17.5493 | 147.0593 | 157.0613 | 149.6211 | -3.1628 | 11.6234 |
| Tb927.5.4420 | 9.9653 | 7.1389 | 20.0563 | 122.7945 | 120.7216 | 99.2183 | -3.1951 | 7.9554 |
| Tb927.11.16980 | 239.1675 | 114.2230 | 120.3378 | 1610.6673 | 1469.2932 | 1501.7675 | -3.3018 | 41.3552 |
| Tb927.4.4815 | 6.6435 | 2.3796 | 2.5070 | 49.6325 | 30.7963 | 28.9717 | -3.3275 | 2.7197 |
| Tb927.6.4520 | 13.2871 | 97.5654 | 52.6478 | 529.7812 | 597.7569 | 571.4971 | -3.3358 | 14.2005 |
| Tb927.3.3960 | 9.9653 | 21.4168 | 7.5211 | 106.9857 | 160.7569 | 138.9056 | -3.3535 | 8.7633 |
| Tb927.10.12660 | 172.7321 | 69.0097 | 75.2112 | 964.7092 | 1056.9302 | 1139.8193 | -3.3539 | 29.1983 |
| Tb927.1.3320 | 19.9306 | 123.7415 | 87.7463 | 792.6498 | 820.4144 | 825.8927 | -3.3641 | 16.7281 |
| Tb927.5.2360 | 6.6435 | 4.7593 | 25.0704 | 116.5445 | 145.6667 | 131.7618 | -3.4038 | 8.1195 |
| Tb927.11.7840 | 13.2871 | 19.0372 | 5.0141 | 105.8827 | 157.0613 | 163.5117 | -3.5103 | 9.0624 |
| Tb927.8.2740 | 6.6435 | 4.7593 | 47.6337 | 272.4274 | 246.0627 | 204.7865 | -3.5849 | 7.5701 |
| Tb927.8.7840 | 3.3218 | 23.7964 | 5.0141 | 110.2945 | 157.0613 | 148.8274 | -3.6158 | 8.0876 |
| Tb927.4.1690 | 6.6435 | 11.8982 | 5.0141 | 93.7503 | 107.4792 | 96.0433 | -3.6312 | 7.7788 |
| Tb927.10.9200 | 33.2177 | 33.3150 | 5.0141 | 306.6187 | 296.8767 | 284.5580 | -3.6621 | 17.7562 |
| Tb927.7.4730 | 3.3218 | 73.7690 | 22.5633 | 475.0016 | 472.7238 | 366.3138 | -3.7022 | 3.2847 |
| Tb927.3.4590 | 13.2871 | 30.9354 | 10.0282 | 242.2802 | 265.1564 | 258.3643 | -3.7790 | 18.4034 |
| Tb927.6.3510 | 26.5742 | 7.1389 | 27.5774 | 338.6041 | 240.8273 | 259.1581 | -3.8137 | 16.9630 |
| Tb927.3.800 | 26.5742 | 11.8982 | 32.5915 | 358.0895 | 333.5243 | 364.7263 | -3.9167 | 26.0879 |
| Tb927.11.12600 | 19.9306 | 7.1389 | 12.5352 | 194.8536 | 186.9338 | 195.6584 | -3.9317 | 15.1827 |

| | | | | | | | | |
|---|---|---|---|---|---|---|---|---|
| Tb927.9.11880 | 3.3218 | 2.3796 | 15.0422 | 96.6915 | 135.1959 | 96.4401 | -3.9470 | 7.4922 |
| Tb927.9.13430 | 39.8612 | 14.2779 | 5.0141 | 323.1629 | 274.3954 | 258.3643 | -3.9532 | 16.0385 |
| Tb927.8.7820 | 186.0192 | 254.6220 | 185.5208 | 3520.2326 | 3369.7350 | 3169.0310 | -3.9940 | 160.9121 |
| Tb927.10.11520 | 16.6089 | 16.6575 | 5.0141 | 175.0006 | 233.4362 | 195.2615 | -4.0043 | 14.4812 |
| Tb927.11.340 | 3.3218 | 38.0743 | 22.5633 | 365.0748 | 375.0994 | 387.3481 | -4.0460 | 24.4226 |
| Tb927.8.2780 | 19.9306 | 11.8982 | 15.0422 | 275.3686 | 247.2946 | 253.6019 | -4.0853 | 20.4961 |
| Tb927.11.7600 | 13.2871 | 14.2779 | 10.0282 | 265.4421 | 268.2361 | 105.9651 | -4.0920 | 10.5475 |
| Tb927.10.12780 | 36.5395 | 7.1389 | 17.5493 | 349.6335 | 295.3369 | 340.9139 | -4.1026 | 21.7865 |
| Tb927.9.12510 | 36.5395 | 9.5186 | 72.7041 | 750.7379 | 673.2079 | 832.6396 | -4.2517 | 23.0575 |
| Tb927.6.4440 | 16.6089 | 7.1389 | 7.5211 | 239.7067 | 132.1163 | 205.5802 | -4.2723 | 12.1500 |
| Tb927.11.8170 | 6.6435 | 2.3796 | 52.6478 | 412.1338 | 378.7949 | 412.3511 | -4.2753 | 3.3128 |
| Tb927.2.3880 | 6.6435 | 2.3796 | 15.0422 | 148.8976 | 156.1374 | 173.0366 | -4.3092 | 11.9282 |
| Tb927.4.5220 | 43.1830 | 47.5929 | 22.5633 | 821.6940 | 805.6321 | 781.8398 | -4.4194 | 58.5946 |
| Tb927.5.3970 | 6.6435 | 7.1389 | 7.5211 | 149.2652 | 198.3284 | 139.3024 | -4.5080 | 11.7646 |
| Tb927.10.13780 | 6.6435 | 7.1389 | 15.0422 | 248.1626 | 223.5814 | 207.1677 | -4.5300 | 16.9630 |
| Tb927.8.5500 | 6.6435 | 7.1389 | 2.5070 | 124.6328 | 126.5729 | 126.9994 | -4.5551 | 9.7444 |
| Tb927.8.6140 | 3.3218 | 2.3796 | 17.5493 | 181.6183 | 163.2206 | 231.7738 | -4.5876 | 12.6071 |
| Tb927.4.2900 | 6.6435 | 2.3796 | 15.0422 | 204.4125 | 190.3214 | 198.4365 | -4.6206 | 14.6746 |
| Tb927.8.6650 | 86.3660 | 14.2779 | 15.0422 | 1077.5772 | 859.5257 | 890.5830 | -4.6397 | 7.0949 |
| Tb927.11.16550 | 36.5395 | 4.7593 | 25.0704 | 572.4284 | 445.9309 | 565.1472 | -4.6575 | 30.3648 |
| Tb927.11.4660 | 3.3218 | 14.2779 | 22.5633 | 293.0157 | 422.8337 | 361.9482 | -4.6693 | 22.8466 |
| Tb927.11.9620 | 19.9306 | 47.5929 | 7.5211 | 627.9433 | 795.1614 | 636.1874 | -4.7444 | 33.7623 |
| Tb927.7.3920 | 19.9306 | 30.9354 | 17.5493 | 639.3404 | 655.0381 | 583.4033 | -4.7567 | 44.9733 |
| Tb927.9.8520 | 6.6435 | 2.3796 | 10.0282 | 184.9271 | 225.7371 | 162.3211 | -4.9311 | 13.0730 |
| Tb927.8.990 | 6.6435 | 7.1389 | 27.5774 | 447.7956 | 485.6582 | 472.6758 | -5.0414 | 31.5624 |
| Tb927.10.3250 | 19.9306 | 11.8982 | 5.0141 | 393.0160 | 388.3418 | 380.2043 | -5.0528 | 27.3224 |
| Tb927.3.5430 | 3.3218 | 11.8982 | 7.5211 | 245.2214 | 286.7139 | 283.3673 | -5.0878 | 18.8697 |
| Tb927.9.13990 | 13.2871 | 33.3150 | 2.5070 | 1040.8124 | 1057.2382 | 1067.5884 | -5.9637 | 57.3724 |
| Tb927.5.3630 | 3.3218 | 2.3796 | 12.5352 | 596.3256 | 509.0634 | 497.6788 | -6.4196 | 25.8419 |
| Tb927.11.5650 | 13.2871 | 2.3796 | 5.0141 | 562.5019 | 540.1677 | 569.1159 | -6.4726 | 27.1562 |
