## Supplementary material for "Forward genetic analysis of anti-trypanosomal nitroaromatic drugs reveals novel genes and pathways of survival": CPW1_Absent: ORFs missing from TbIEL after 1 week of passage

| GENE ID | CP_W1_R1_+Dox | CP_W1_R2_+Dox | CP_W1_R2_+Dox | IEL_R1_2024 | IEL_R2_2024 | IEL_R3_2024 | Log2FC (CP/IEL) | -Log10 (Deseq_padj) |
| --- | --- | --- | --- | --- | --- | --- | --- | --- |
| Tb927.10.12740 | 0.0000 | 0.0000 | 0.0000 | 215.5321 | 204.3467 | 259.5522 | -8.9315 | 11.2580 |
| Tb927.4.3560 | 2.4619 | 0.0000 | 0.0000 | 420.3273 | 372.2983 | 288.0081 | -8.6400 | 10.6271 |
| Tb927.3.4500 | 0.0000 | 0.0000 | 0.0000 | 187.6958 | 169.9550 | 152.6270 | -8.5191 | 10.0860 |
| Tb927.7.6750 | 0.0000 | 0.0000 | 2.7089 | 286.3157 | 283.1470 | 307.8410 | -8.3388 | 9.9268 |
| Tb927.11.550 | 0.0000 | 0.0000 | 0.0000 | 130.4327 | 152.2583 | 166.8550 | -8.3360 | 9.5712 |
| Tb927.11.530 | 0.0000 | 0.0000 | 0.0000 | 119.2982 | 109.5191 | 98.3022 | -7.8776 | 8.3348 |
| Tb927.10.12330 | 0.0000 | 0.0000 | 0.0000 | 125.2631 | 83.1410 | 104.7694 | -7.8141 | 8.0731 |
| Tb927.9.3360 | 0.0000 | 0.0000 | 0.0000 | 114.9239 | 92.1563 | 101.7514 | -7.7942 | 8.0999 |
| Tb927.9.6870 | 0.0000 | 0.0000 | 0.0000 | 114.1286 | 84.8105 | 107.7875 | -7.7841 | 8.0426 |
| Tb927.11.8090 | 0.0000 | 2.4020 | 0.0000 | 233.4268 | 151.9244 | 206.9519 | -7.7716 | 8.3407 |
| Tb927.2.5000 | 0.0000 | 0.0000 | 0.0000 | 79.1345 | 73.4580 | 100.8891 | -7.5089 | 7.2997 |
| Tb927.1.820 | 0.0000 | 0.0000 | 0.0000 | 97.4269 | 73.1241 | 78.4693 | -7.4837 | 7.2510 |
| Tb927.10.15190 | 0.0000 | 0.0000 | 0.0000 | 81.1228 | 65.7783 | 98.3022 | -7.4609 | 7.1494 |
| Tb927.11.11135 | 0.0000 | 0.0000 | 2.7089 | 168.2104 | 122.8751 | 181.5141 | -7.4458 | 7.5444 |
| Tb927.11.14950 | 0.0000 | 0.0000 | 0.0000 | 64.0234 | 97.4987 | 71.1397 | -7.3867 | 6.9471 |
| Tb927.10.7120 | 0.0000 | 0.0000 | 0.0000 | 87.8830 | 75.1275 | 62.5167 | -7.3412 | 6.8798 |
| Tb927.3.2240 | 0.0000 | 0.0000 | 0.0000 | 106.5730 | 49.7511 | 63.8102 | -7.3055 | 6.5357 |
| Tb927.11.1660 | 0.0000 | 0.0000 | 0.0000 | 90.6666 | 36.7290 | 91.8349 | -7.2989 | 6.3763 |
| Tb927.11.11520 | 0.0000 | 0.0000 | 2.7089 | 146.3391 | 142.5752 | 132.7942 | -7.2822 | 7.2510 |
| Tb927.3.4450 | 0.0000 | 0.0000 | 0.0000 | 60.4444 | 78.8004 | 70.2774 | -7.2351 | 6.6284 |
| Tb927.8.1920 | 0.0000 | 0.0000 | 0.0000 | 90.6666 | 58.4325 | 58.6364 | -7.2222 | 6.4999 |
| Tb927.11.950 | 0.0000 | 7.2059 | 0.0000 | 357.8946 | 388.6594 | 375.5315 | -7.2170 | 14.6745 |
| Tb927.11.10950 | 0.0000 | 0.0000 | 0.0000 | 59.6491 | 71.4546 | 75.0201 | -7.2112 | 6.5759 |
| Tb927.9.12160 | 0.0000 | 0.0000 | 0.0000 | 67.2046 | 64.1088 | 46.9953 | -7.0025 | 6.0218 |
| Tb927.3.2400 | 0.0000 | 0.0000 | 0.0000 | 57.6608 | 54.7596 | 65.1036 | -6.9953 | 6.0596 |
| Tb927.9.11580 | 0.0000 | 0.0000 | 0.0000 | 52.4912 | 55.4274 | 67.2594 | -6.9761 | 5.9966 |
| Tb927.8.3020 | 0.0000 | 0.0000 | 0.0000 | 66.4093 | 60.7698 | 36.2166 | -6.8767 | 5.6231 |
| Tb927.9.11600 | 0.0000 | 0.0000 | 0.0000 | 42.9473 | 59.7681 | 60.3610 | -6.8733 | 5.7206 |
| Tb927.9.12390 | 0.0000 | 0.0000 | 0.0000 | 47.3216 | 50.0850 | 64.6725 | -6.8639 | 5.7133 |
| Tb927.9.11100 | 0.0000 | 0.0000 | 0.0000 | 50.9006 | 72.4563 | 37.9412 | -6.8586 | 5.5766 |
| Tb927.10.12990 | 0.0000 | 0.0000 | 0.0000 | 67.6023 | 56.7630 | 35.3543 | -6.8438 | 5.5454 |
| Tb927.10.11510 | 0.0000 | 0.0000 | 0.0000 | 43.7427 | 29.0493 | 83.2119 | -6.8078 | 5.2249 |
| Tb927.10.780 | 0.0000 | 0.0000 | 0.0000 | 49.3099 | 63.7749 | 41.8215 | -6.8000 | 5.5431 |
| Tb927.11.2270 | 0.0000 | 0.0000 | 0.0000 | 43.7427 | 50.4189 | 59.9298 | -6.7912 | 5.5567 |
| Tb927.4.3430 | 2.4619 | 0.0000 | 0.0000 | 128.0467 | 99.8360 | 67.6905 | -6.7698 | 5.8861 |
| Tb927.10.5760 | 0.0000 | 0.0000 | 0.0000 | 64.0234 | 35.0595 | 52.1691 | -6.7638 | 5.3853 |
| Tb927.4.1820 | 0.0000 | 0.0000 | 0.0000 | 48.9123 | 32.3883 | 69.4151 | -6.7582 | 5.2938 |
| Tb927.8.6440 | 0.0000 | 0.0000 | 0.0000 | 65.6140 | 42.4053 | 37.5100 | -6.7090 | 5.2674 |
| Tb927.11.3280 | 0.0000 | 0.0000 | 0.0000 | 51.2982 | 47.0799 | 42.2527 | -6.6597 | 5.2797 |
| Tb927.10.12640 | 0.0000 | 0.0000 | 0.0000 | 51.6959 | 23.7069 | 63.3790 | -6.6390 | 4.9097 |
| Tb927.11.5230 | 0.0000 | 0.0000 | 0.0000 | 75.1579 | 41.0697 | 19.8329 | -6.6123 | 4.6648 |
| Tb927.11.6100 | 0.0000 | 0.0000 | 0.0000 | 31.8129 | 78.8004 | 24.5755 | -6.6045 | 4.6684 |
| Tb927.3.720 | 0.0000 | 2.4020 | 0.0000 | 110.5497 | 73.7919 | 78.9004 | -6.6020 | 5.6206 |
| Tb927.11.11940 | 0.0000 | 0.0000 | 0.0000 | 42.1520 | 54.7596 | 36.2166 | -6.5814 | 5.0445 |
| Tb927.10.5070 | 0.0000 | 2.4020 | 0.0000 | 85.0994 | 108.1835 | 62.0856 | -6.5595 | 5.4920 |
| Tb927.7.4980 | 2.4619 | 0.0000 | 0.0000 | 81.9181 | 72.1224 | 101.3202 | -6.5577 | 5.5632 |
| Tb927.1.2700 | 0.0000 | 2.4020 | 0.0000 | 70.7836 | 89.1512 | 93.1284 | -6.5454 | 5.5539 |
| Tb927.6.4960 | 0.0000 | 0.0000 | 0.0000 | 53.2865 | 30.0510 | 42.6838 | -6.5006 | 4.8175 |
| Tb927.10.5630 | 0.0000 | 0.0000 | 0.0000 | 48.1169 | 48.4155 | 28.0247 | -6.4853 | 4.7690 |
| Tb927.4.5230 | 2.4619 | 0.0000 | 0.0000 | 83.9064 | 76.4631 | 79.3316 | -6.4670 | 5.4215 |
| Tb927.11.520 | 0.0000 | 0.0000 | 0.0000 | 38.9707 | 30.0510 | 48.7199 | -6.4023 | 4.6362 |
| Tb927.4.3190 | 0.0000 | 0.0000 | 0.0000 | 34.9941 | 46.4121 | 35.3543 | -6.3919 | 4.6552 |
| Tb927.10.16030 | 0.0000 | 0.0000 | 0.0000 | 37.3801 | 53.0901 | 25.4378 | -6.3820 | 4.4955 |
| Tb927.8.2780 | 0.0000 | 0.0000 | 10.8357 | 297.8478 | 268.1215 | 275.5048 | -6.3793 | 14.6745 |
| Tb927.4.3620 | 0.0000 | 4.8039 | 0.0000 | 106.1754 | 162.2753 | 142.7106 | -6.3557 | 7.0233 |
| Tb927.10.8960 | 0.0000 | 0.0000 | 0.0000 | 46.5263 | 27.7137 | 38.8035 | -6.3438 | 4.4983 |
| Tb927.10.330 | 0.0000 | 0.0000 | 0.0000 | 49.7076 | 38.7324 | 22.8509 | -6.3226 | 4.3564 |

| | | | | | | | | |
|---|---|---|---|---|---|---|---|---|
| Tb927.10.9840 | 0.0000 | 0.0000 | 0.0000 | 43.7427 | 32.0544 | 30.1805 | -6.2514 | 4.3379 |
| Tb927.11.760 | 0.0000 | 0.0000 | 0.0000 | 26.6433 | 22.3713 | 56.4806 | -6.2433 | 4.0851 |
| Tb927.7.6660 | 0.0000 | 0.0000 | 0.0000 | 35.3918 | 37.7307 | 30.6116 | -6.2210 | 4.3105 |
| Tb927.9.9780 | 0.0000 | 0.0000 | 0.0000 | 39.7661 | 29.0493 | 34.4920 | -6.2142 | 4.2802 |
| Tb927.10.13220 | 0.0000 | 0.0000 | 0.0000 | 38.9707 | 30.0510 | 33.6297 | -6.2051 | 4.2705 |
| Tb927.7.6700 | 0.0000 | 0.0000 | 0.0000 | 23.0643 | 40.4019 | 38.8035 | -6.2003 | 4.1690 |
| Tb927.5.4440 | 0.0000 | 2.4020 | 0.0000 | 71.9766 | 57.4308 | 62.5167 | -6.1461 | 4.7453 |
| Tb927.10.14550 | 0.0000 | 2.4020 | 0.0000 | 68.3976 | 43.0731 | 77.6070 | -6.1237 | 4.5930 |
| Tb927.3.3060 | 4.9239 | 2.4020 | 0.0000 | 148.3274 | 159.9380 | 214.2815 | -6.1147 | 9.6626 |
| Tb927.10.11220 | 0.0000 | 0.0000 | 0.0000 | 33.4035 | 36.3951 | 25.4378 | -6.0979 | 4.0259 |
| Tb927.6.1090 | 0.0000 | 0.0000 | 0.0000 | 37.3801 | 35.0595 | 22.4198 | -6.0922 | 3.9710 |
| Tb927.8.5880 | 0.0000 | 0.0000 | 0.0000 | 21.8713 | 34.7256 | 36.6477 | -6.0668 | 3.9167 |
| Tb927.3.3110 | 0.0000 | 2.4020 | 0.0000 | 112.1403 | 41.7375 | 26.7313 | -6.0587 | 4.0361 |
| Tb927.11.4660 | 14.7717 | 2.4020 | 0.0000 | 316.9355 | 458.4444 | 393.2087 | -6.0545 | 21.6044 |
| Tb927.11.16220 | 0.0000 | 0.0000 | 2.7089 | 94.2456 | 38.0646 | 39.2346 | -5.9841 | 4.1241 |
| Tb927.10.15410 | 0.0000 | 2.4020 | 0.0000 | 74.7602 | 38.3985 | 56.9118 | -5.9712 | 4.2802 |
| Tb927.11.3520 | 0.0000 | 0.0000 | 0.0000 | 27.8362 | 17.3628 | 41.3904 | -5.9584 | 3.6100 |
| Tb927.11.4280 | 0.0000 | 0.0000 | 0.0000 | 29.0292 | 23.3730 | 34.0608 | -5.9570 | 3.7466 |
| Tb927.11.1280 | 0.0000 | 0.0000 | 0.0000 | 36.9824 | 22.0374 | 26.7313 | -5.9454 | 3.6905 |
| Tb927.9.4680 | 0.0000 | 2.4020 | 0.0000 | 70.3859 | 62.4393 | 32.3362 | -5.9306 | 4.1479 |
| Tb927.11.9320 | 0.0000 | 0.0000 | 0.0000 | 31.0175 | 27.0459 | 26.3001 | -5.9223 | 3.7076 |
| Tb927.11.14880 | 0.0000 | 0.0000 | 0.0000 | 19.4854 | 25.7103 | 38.8035 | -5.9154 | 3.5849 |
| Tb927.5.1770 | 0.0000 | 0.0000 | 0.0000 | 25.4503 | 32.0544 | 26.3001 | -5.9133 | 3.6825 |
| Tb927.11.2740 | 0.0000 | 0.0000 | 0.0000 | 22.6667 | 37.3968 | 21.9886 | -5.8835 | 3.5499 |
| Tb927.7.2670 | 7.3858 | 2.4020 | 0.0000 | 227.8595 | 189.3212 | 169.4419 | -5.8672 | 11.7107 |
| Tb927.4.4770 | 9.8478 | 0.0000 | 10.8357 | 368.6314 | 372.9661 | 422.5269 | -5.8500 | 23.8183 |
| Tb927.11.570 | 0.0000 | 0.0000 | 0.0000 | 32.2105 | 26.7120 | 20.6952 | -5.8392 | 3.5100 |
| Tb927.11.5855 | 0.0000 | 2.4020 | 0.0000 | 71.1813 | 42.0714 | 41.8215 | -5.8386 | 4.0456 |
| Tb927.9.9690 | 0.0000 | 0.0000 | 0.0000 | 44.1403 | 11.3526 | 24.1444 | -5.8381 | 3.2100 |
| Tb927.7.6490 | 0.0000 | 0.0000 | 0.0000 | 29.0292 | 20.3679 | 29.3182 | -5.8216 | 3.4834 |
| Tb927.3.4830 | 0.0000 | 0.0000 | 13.5446 | 238.1987 | 206.6840 | 259.1211 | -5.7964 | 14.2063 |
| Tb927.7.1390 | 0.0000 | 0.0000 | 0.0000 | 31.4152 | 26.3781 | 19.4017 | -5.7947 | 3.4132 |
| Tb927.8.1890 | 0.0000 | 0.0000 | 0.0000 | 29.4269 | 19.3662 | 28.0247 | -5.7864 | 3.4057 |
| Tb927.9.1790 | 0.0000 | 0.0000 | 0.0000 | 39.3684 | 19.7001 | 16.8148 | -5.7694 | 3.2433 |
| Tb927.4.4390 | 0.0000 | 0.0000 | 0.0000 | 13.1228 | 42.4053 | 19.8329 | -5.7613 | 3.1254 |
| Tb927.10.4050 | 2.4619 | 0.0000 | 0.0000 | 75.9532 | 35.3934 | 35.3543 | -5.7584 | 3.7952 |
| Tb927.3.2190 | 0.0000 | 0.0000 | 2.7089 | 68.7953 | 25.3764 | 50.0134 | -5.7327 | 3.7255 |
| Tb927.10.3660 | 0.0000 | 0.0000 | 0.0000 | 29.8245 | 7.3458 | 36.6477 | -5.7279 | 2.9301 |
| Tb927.11.16470 | 0.0000 | 0.0000 | 0.0000 | 32.6082 | 29.7171 | 10.3476 | -5.7083 | 3.0495 |
| Tb927.11.9405 | 0.0000 | 2.4020 | 0.0000 | 48.9123 | 36.3951 | 56.0495 | -5.7043 | 3.8605 |
| Tb927.10.14900 | 0.0000 | 4.8039 | 0.0000 | 110.1520 | 72.7902 | 75.8824 | -5.6890 | 5.3010 |
| Tb927.10.6070 | 0.0000 | 0.0000 | 0.0000 | 20.6784 | 29.0493 | 21.9886 | -5.6888 | 3.2433 |
| Tb927.10.2970 | 0.0000 | 0.0000 | 0.0000 | 11.9298 | 28.3815 | 30.1805 | -5.6633 | 3.0450 |
| Tb927.11.7480 | 0.0000 | 0.0000 | 0.0000 | 50.1052 | 7.0119 | 13.3656 | -5.6622 | 2.6558 |
| Tb927.10.12610 | 0.0000 | 0.0000 | 0.0000 | 25.4503 | 25.7103 | 18.9706 | -5.6563 | 3.1904 |
| Tb927.9.10630 | 0.0000 | 0.0000 | 0.0000 | 38.1754 | 15.6933 | 15.9525 | -5.6490 | 2.9934 |
| Tb927.10.7925 | 0.0000 | 0.0000 | 0.0000 | 35.3918 | 14.0238 | 20.2640 | -5.6457 | 3.0279 |
| Tb927.9.10790 | 0.0000 | 2.4020 | 2.7089 | 87.0877 | 78.4665 | 79.3316 | -5.6024 | 5.2690 |
| Tb927.2.3480 | 0.0000 | 0.0000 | 0.0000 | 27.8362 | 12.0204 | 27.5936 | -5.5981 | 2.9580 |
| Tb927.6.4530 | 0.0000 | 0.0000 | 0.0000 | 21.8713 | 32.7222 | 11.2099 | -5.5657 | 2.8613 |
| Tb927.6.4330 | 0.0000 | 0.0000 | 0.0000 | 27.8362 | 12.3543 | 25.0067 | -5.5493 | 2.8978 |
| Tb927.7.1770 | 0.0000 | 0.0000 | 5.4178 | 104.1871 | 73.4580 | 58.6364 | -5.5424 | 4.9477 |
| Tb927.6.3650 | 0.0000 | 0.0000 | 0.0000 | 34.1988 | 7.6797 | 22.4198 | -5.5291 | 2.6799 |
| Tb927.7.4240 | 0.0000 | 0.0000 | 0.0000 | 17.8947 | 23.3730 | 22.8509 | -5.5266 | 2.9659 |
| Tb927.11.4105 | 0.0000 | 0.0000 | 0.0000 | 29.0292 | 14.0238 | 20.6952 | -5.5173 | 2.8767 |
| Tb927.10.8890 | 2.4619 | 0.0000 | 0.0000 | 46.1286 | 56.4291 | 21.1263 | -5.5140 | 3.3607 |
| Tb927.3.1340 | 0.0000 | 0.0000 | 0.0000 | 35.3918 | 15.6933 | 12.0722 | -5.5046 | 2.7341 |
| Tb927.11.12950 | 0.0000 | 0.0000 | 0.0000 | 18.6900 | 24.0408 | 20.2640 | -5.5014 | 2.9257 |
| Tb927.10.5870 | 0.0000 | 4.8039 | 0.0000 | 81.1228 | 81.8055 | 62.5167 | -5.4908 | 4.9053 |

| | | | | | | | | |
|---|---|---|---|---|---|---|---|---|
| Tb927.8.6400 | 0.0000 | 0.0000 | 0.0000 | 16.3041 | 27.7137 | 18.1083 | -5.4820 | 2.8475 |
| Tb927.6.3480 | 0.0000 | 0.0000 | 0.0000 | 25.8479 | 20.7018 | 15.5214 | -5.4800 | 2.8580 |
| Tb927.4.3630 | 0.0000 | 2.4020 | 0.0000 | 40.9590 | 35.0595 | 43.5461 | -5.4632 | 3.4793 |
| Tb927.10.3410 | 0.0000 | 0.0000 | 0.0000 | 21.4737 | 21.7035 | 17.2460 | -5.4413 | 2.8242 |
| Tb927.11.8120 | 0.0000 | 2.4020 | 0.0000 | 58.8538 | 30.7188 | 26.7313 | -5.4237 | 3.2573 |
| Tb927.8.6260 | 0.0000 | 0.0000 | 0.0000 | 23.0643 | 21.7035 | 14.6591 | -5.4175 | 2.7574 |
| Tb927.11.12790 | 0.0000 | 0.0000 | 2.7089 | 45.3333 | 33.3900 | 37.0789 | -5.4172 | 3.3874 |
| Tb927.7.4250 | 0.0000 | 0.0000 | 0.0000 | 15.5088 | 24.7086 | 18.9706 | -5.4118 | 2.7497 |
| Tb927.10.310 | 12.3097 | 2.4020 | 0.0000 | 201.6139 | 171.6245 | 260.8457 | -5.3951 | 13.5862 |
| Tb927.4.5310 | 17.2336 | 0.0000 | 0.0000 | 258.4794 | 225.3824 | 236.2701 | -5.3757 | 2.9614 |
| Tb927.9.9870 | 24.6194 | 0.0000 | 0.0000 | 351.1343 | 312.5302 | 355.6986 | -5.3668 | 2.1225 |
| Tb927.6.5070 | 2.4619 | 2.4020 | 0.0000 | 50.1052 | 94.8275 | 61.6544 | -5.3646 | 4.5095 |
| Tb927.9.2800 | 2.4619 | 0.0000 | 0.0000 | 44.9357 | 42.7392 | 23.7132 | -5.3624 | 3.2157 |
| Tb927.7.2090 | 4.9239 | 0.0000 | 10.8357 | 216.7250 | 220.7078 | 184.5321 | -5.3581 | 14.1028 |
| Tb927.8.6890 | 0.0000 | 0.0000 | 0.0000 | 31.8129 | 12.6882 | 12.5033 | -5.3564 | 2.5297 |
| Tb927.8.2300 | 0.0000 | 0.0000 | 0.0000 | 16.7017 | 26.3781 | 13.7968 | -5.3550 | 2.6265 |
| Tb927.10.2640 | 0.0000 | 0.0000 | 0.0000 | 14.3158 | 21.3696 | 20.6952 | -5.3412 | 2.6456 |
| Tb927.11.13110 | 0.0000 | 0.0000 | 0.0000 | 24.6550 | 18.6984 | 12.5033 | -5.3279 | 2.5894 |
| Tb927.10.10320 | 0.0000 | 0.0000 | 0.0000 | 14.7134 | 30.7188 | 10.3476 | -5.3276 | 2.4834 |
| Tb927.3.5330 | 0.0000 | 0.0000 | 0.0000 | 23.8596 | 10.3509 | 21.5575 | -5.3238 | 2.5450 |
| Tb927.2.4150 | 0.0000 | 0.0000 | 0.0000 | 27.0409 | 14.6916 | 13.7968 | -5.3188 | 2.5575 |
| Tb927.11.14165 | 0.0000 | 0.0000 | 0.0000 | 22.6667 | 18.0306 | 14.6591 | -5.3147 | 2.6044 |
| Tb927.11.16270 | 0.0000 | 0.0000 | 0.0000 | 15.5088 | 21.7035 | 18.1083 | -5.3141 | 2.6152 |
| Tb927.10.1820 | 0.0000 | 0.0000 | 0.0000 | 20.2807 | 16.0272 | 18.9706 | -5.3120 | 2.6218 |
| Tb927.7.5310 | 0.0000 | 0.0000 | 0.0000 | 31.0175 | 15.0255 | 9.0541 | -5.3079 | 2.4246 |
| Tb927.1.5180 | 0.0000 | 0.0000 | 0.0000 | 21.4737 | 19.7001 | 13.7968 | -5.3050 | 2.5894 |
| Tb927.11.6690 | 0.0000 | 0.0000 | 0.0000 | 17.8947 | 21.3696 | 15.5214 | -5.3002 | 2.5961 |
| Tb927.10.6990 | 0.0000 | 4.8039 | 0.0000 | 87.8830 | 45.4104 | 63.3790 | -5.2943 | 4.3140 |
| Tb927.8.2185 | 0.0000 | 0.0000 | 0.0000 | 31.4152 | 14.6916 | 8.1918 | -5.2869 | 2.3633 |
| Tb927.3.2960 | 0.0000 | 0.0000 | 0.0000 | 16.3041 | 23.7069 | 14.2279 | -5.2862 | 2.5487 |
| Tb927.8.1930 | 0.0000 | 0.0000 | 10.8357 | 109.7543 | 133.2260 | 142.2795 | -5.2459 | 8.7008 |
| Tb927.3.1260 | 0.0000 | 0.0000 | 0.0000 | 24.2573 | 17.6967 | 10.7787 | -5.2450 | 2.4427 |
| Tb927.4.540 | 0.0000 | 0.0000 | 0.0000 | 19.0877 | 17.6967 | 15.9525 | -5.2447 | 2.5242 |
| Tb927.5.2040 | 0.0000 | 0.0000 | 0.0000 | 12.7251 | 30.3849 | 9.4853 | -5.2429 | 2.3257 |
| Tb927.7.1860 | 0.0000 | 0.0000 | 0.0000 | 19.8830 | 10.3509 | 21.9886 | -5.2290 | 2.4217 |
| Tb927.11.9295 | 0.0000 | 2.4020 | 0.0000 | 20.2807 | 43.4070 | 37.5100 | -5.2236 | 2.9714 |
| Tb927.8.1080 | 0.0000 | 0.0000 | 0.0000 | 27.8362 | 15.0255 | 9.0541 | -5.2222 | 2.3296 |
| Tb927.7.1820 | 0.0000 | 0.0000 | 0.0000 | 15.9064 | 17.0289 | 18.9706 | -5.2214 | 2.4910 |
| Tb927.9.13240 | 0.0000 | 0.0000 | 0.0000 | 34.5965 | 2.3373 | 14.6591 | -5.2116 | 1.9556 |
| Tb927.8.770 | 0.0000 | 0.0000 | 0.0000 | 17.8947 | 16.3611 | 17.2460 | -5.2102 | 2.4763 |
| Tb927.10.4860 | 4.9239 | 0.0000 | 16.2535 | 259.2747 | 241.7435 | 229.3717 | -5.1724 | 17.0875 |
| Tb927.10.8580 | 0.0000 | 0.0000 | 0.0000 | 24.2573 | 15.6933 | 9.9164 | -5.1642 | 2.3010 |
| Tb927.11.3150 | 0.0000 | 0.0000 | 0.0000 | 15.1111 | 13.6899 | 20.6952 | -5.1522 | 2.3588 |
| Tb927.11.6210 | 0.0000 | 0.0000 | 0.0000 | 7.5556 | 11.6865 | 30.1805 | -5.1493 | 2.1479 |
| Tb927.4.4660 | 0.0000 | 0.0000 | 0.0000 | 14.7134 | 19.3662 | 15.0902 | -5.1441 | 2.3586 |
| Tb927.8.4690 | 0.0000 | 0.0000 | 0.0000 | 24.2573 | 4.6746 | 20.2640 | -5.1425 | 2.0949 |
| Tb927.4.890 | 0.0000 | 0.0000 | 13.5446 | 137.5906 | 160.6058 | 147.8844 | -5.1347 | 10.2734 |
| Tb927.11.2440 | 0.0000 | 0.0000 | 0.0000 | 17.4971 | 14.6916 | 16.3837 | -5.1256 | 2.3395 |
| Tb927.10.6610 | 0.0000 | 0.0000 | 0.0000 | 23.8596 | 14.0238 | 10.3476 | -5.1158 | 2.2374 |
| Tb927.11.11120 | 0.0000 | 0.0000 | 2.7089 | 41.3567 | 23.7069 | 28.8870 | -5.1153 | 2.8613 |
| Tb927.7.4360 | 0.0000 | 0.0000 | 0.0000 | 23.0643 | 10.6848 | 14.2279 | -5.1074 | 2.2382 |
| Tb927.9.8570 | 0.0000 | 0.0000 | 0.0000 | 13.5205 | 3.0051 | 31.4739 | -5.1064 | 1.9054 |
| Tb927.11.7702 | 0.0000 | 0.0000 | 0.0000 | 23.8596 | 13.3560 | 10.3476 | -5.0956 | 2.2046 |
| Tb927.11.10620 | 0.0000 | 0.0000 | 0.0000 | 19.8830 | 15.6933 | 11.6410 | -5.0854 | 2.2448 |
| Tb927.7.1940 | 0.0000 | 0.0000 | 0.0000 | 26.2456 | 9.3492 | 11.6410 | -5.0850 | 2.1407 |
| Tb927.10.12110 | 0.0000 | 0.0000 | 0.0000 | 14.7134 | 20.3679 | 12.0722 | -5.0842 | 2.2426 |
| Tb927.10.9440 | 0.0000 | 0.0000 | 0.0000 | 19.0877 | 21.3696 | 6.4672 | -5.0777 | 2.1068 |
| Tb927.7.5600 | 0.0000 | 0.0000 | 0.0000 | 22.2690 | 6.0102 | 18.5394 | -5.0712 | 2.0805 |
| Tb927.6.3970 | 0.0000 | 0.0000 | 0.0000 | 17.0994 | 16.3611 | 12.5033 | -5.0467 | 2.2105 |

| | | | | | | | | |
|---|---|---|---|---|---|---|---|---|
| Tb927.9.9520 | 0.0000 | 0.0000 | 16.2535 | 217.1227 | 141.2396 | 165.5615 | -5.0404 | 2.5961 |
| Tb927.11.7850 | 0.0000 | 0.0000 | 0.0000 | 21.4737 | 20.3679 | 3.8803 | -5.0401 | 1.9429 |
| Tb927.8.1030 | 0.0000 | 0.0000 | 0.0000 | 15.1111 | 18.3645 | 12.0722 | -5.0340 | 2.1852 |
| Tb927.11.5830 | 0.0000 | 0.0000 | 0.0000 | 17.0994 | 13.3560 | 15.0902 | -5.0327 | 2.1962 |
| Tb927.10.1440 | 0.0000 | 0.0000 | 0.0000 | 14.3158 | 15.6933 | 15.5214 | -5.0326 | 2.2023 |
| Tb927.6.3450 | 0.0000 | 0.0000 | 0.0000 | 11.5322 | 22.7052 | 11.2099 | -5.0316 | 2.1251 |
| Tb927.3.2475 | 0.0000 | 2.4020 | 2.7089 | 41.7544 | 48.7494 | 73.7266 | -5.0244 | 3.8555 |
| Tb927.8.8235 | 0.0000 | 0.0000 | 0.0000 | 20.6784 | 10.3509 | 14.2279 | -5.0231 | 2.1378 |
| Tb927.6.2510 | 0.0000 | 0.0000 | 0.0000 | 24.2573 | 8.3475 | 12.5033 | -5.0182 | 2.0582 |
| Tb927.8.3840 | 0.0000 | 0.0000 | 0.0000 | 18.6900 | 8.3475 | 17.6771 | -5.0051 | 2.0862 |
| Tb927.9.17940 | 0.0000 | 0.0000 | 0.0000 | 17.0994 | 15.3594 | 12.0722 | -5.0009 | 2.1442 |
| Tb927.10.5060 | 0.0000 | 0.0000 | 0.0000 | 15.5088 | 17.3628 | 11.6410 | -5.0007 | 2.1407 |
| Tb927.7.6465 | 0.0000 | 2.4020 | 0.0000 | 24.2573 | 24.3747 | 37.5100 | -4.9898 | 2.6855 |
| Tb927.11.4450 | 0.0000 | 0.0000 | 0.0000 | 16.7017 | 13.6899 | 13.3656 | -4.9752 | 2.1162 |
| Tb927.10.12210 | 0.0000 | 0.0000 | 0.0000 | 11.1345 | 16.0272 | 16.3837 | -4.9684 | 2.0934 |
| Tb927.11.14220 | 7.3858 | 0.0000 | 2.7089 | 90.2690 | 137.2328 | 85.3677 | -4.9578 | 7.2557 |
| Tb927.6.4720 | 0.0000 | 12.0099 | 5.4178 | 188.0935 | 191.6585 | 163.8369 | -4.9494 | 13.1815 |
| Tb927.10.11060 | 0.0000 | 0.0000 | 0.0000 | 8.7485 | 8.6814 | 25.4378 | -4.9437 | 1.9230 |
| Tb927.10.10290 | 0.0000 | 0.0000 | 0.0000 | 14.7134 | 17.6967 | 10.3476 | -4.9430 | 2.0460 |
| Tb927.10.10370 | 0.0000 | 0.0000 | 0.0000 | 15.1111 | 15.0255 | 12.5033 | -4.9383 | 2.0663 |
| Tb927.7.2660 | 0.0000 | 0.0000 | 2.7089 | 25.8479 | 32.3883 | 24.5755 | -4.9345 | 2.6391 |
| Tb927.11.3320 | 0.0000 | 0.0000 | 0.0000 | 26.2456 | 10.0170 | 6.0361 | -4.9264 | 1.8536 |
| Tb927.4.1830 | 0.0000 | 0.0000 | 0.0000 | 14.7134 | 21.0357 | 6.4672 | -4.9254 | 1.9246 |
| Tb927.9.13510 | 0.0000 | 0.0000 | 24.3802 | 234.2221 | 259.1062 | 233.6832 | -4.9131 | 1.7579 |
| Tb927.6.4950 | 0.0000 | 0.0000 | 0.0000 | 24.6550 | 9.0153 | 8.1918 | -4.9111 | 1.8859 |
| Tb927.4.3400 | 0.0000 | 2.4020 | 0.0000 | 37.7778 | 18.0306 | 25.4378 | -4.9054 | 2.5289 |
| Tb927.7.4390 | 0.0000 | 0.0000 | 2.7089 | 21.8713 | 27.7137 | 31.4739 | -4.9027 | 2.5894 |
| Tb927.3.5280 | 0.0000 | 0.0000 | 0.0000 | 9.9415 | 22.3713 | 9.0541 | -4.8962 | 1.9084 |
| Tb927.8.4280 | 0.0000 | 2.4020 | 0.0000 | 33.4035 | 19.7001 | 27.1624 | -4.8879 | 2.5452 |
| Tb927.7.5450 | 0.0000 | 0.0000 | 0.0000 | 14.3158 | 12.0204 | 14.6591 | -4.8807 | 1.9846 |
| Tb927.3.1330 | 0.0000 | 0.0000 | 0.0000 | 17.0994 | 13.0221 | 10.7787 | -4.8780 | 1.9649 |
| Tb927.11.13730 | 0.0000 | 0.0000 | 0.0000 | 15.5088 | 15.3594 | 9.9164 | -4.8745 | 1.9575 |
| Tb927.10.5120 | 0.0000 | 0.0000 | 0.0000 | 8.7485 | 10.6848 | 21.1263 | -4.8645 | 1.8877 |
| Tb927.11.15440 | 0.0000 | 0.0000 | 0.0000 | 17.0994 | 13.0221 | 10.3476 | -4.8628 | 1.9435 |
| Tb927.8.5780 | 0.0000 | 0.0000 | 0.0000 | 6.7602 | 13.0221 | 20.6952 | -4.8621 | 1.8598 |
| Tb927.7.4380 | 0.0000 | 0.0000 | 0.0000 | 14.7134 | 12.3543 | 13.3656 | -4.8611 | 1.9630 |
| Tb927.8.4270 | 0.0000 | 0.0000 | 0.0000 | 18.2924 | 8.3475 | 13.7968 | -4.8604 | 1.9068 |
| Tb927.6.3250 | 0.0000 | 0.0000 | 0.0000 | 14.7134 | 20.0340 | 5.6049 | -4.8603 | 1.8287 |
| Tb927.10.12010 | 0.0000 | 0.0000 | 0.0000 | 27.4386 | 2.0034 | 10.7787 | -4.8523 | 1.5828 |
| Tb927.11.12680 | 0.0000 | 0.0000 | 0.0000 | 14.3158 | 15.0255 | 10.7787 | -4.8507 | 1.9400 |
| Tb927.9.15490 | 0.0000 | 0.0000 | 0.0000 | 11.9298 | 16.0272 | 12.0722 | -4.8475 | 1.9362 |
| Tb927.3.2210 | 0.0000 | 0.0000 | 0.0000 | 12.3275 | 5.6763 | 21.9886 | -4.8433 | 1.7953 |
| Tb927.9.3490 | 0.0000 | 0.0000 | 0.0000 | 23.8596 | 13.3560 | 2.5869 | -4.8394 | 1.6379 |
| Tb927.7.480 | 0.0000 | 0.0000 | 0.0000 | 14.3158 | 14.6916 | 10.7787 | -4.8386 | 1.9246 |
| Tb927.5.3630 | 41.8530 | 0.0000 | 18.9624 | 645.0055 | 551.9364 | 540.6619 | -4.8376 | 3.7874 |
| Tb927.10.9400 | 0.0000 | 0.0000 | 0.0000 | 10.7368 | 11.3526 | 17.6771 | -4.8364 | 1.9040 |
| Tb927.11.410 | 0.0000 | 2.4020 | 0.0000 | 23.0643 | 22.0374 | 32.3362 | -4.8361 | 2.4910 |
| Tb927.7.2410 | 0.0000 | 0.0000 | 0.0000 | 7.9532 | 6.3441 | 25.0067 | -4.8182 | 1.7210 |
| Tb927.4.3780 | 0.0000 | 0.0000 | 0.0000 | 21.8713 | 7.3458 | 9.9164 | -4.8134 | 1.7884 |
| Tb927.3.5250 | 4.9239 | 0.0000 | 2.7089 | 44.1403 | 89.8190 | 77.1758 | -4.8032 | 4.9417 |
| Tb927.11.730 | 0.0000 | 0.0000 | 0.0000 | 13.9181 | 10.0170 | 14.6591 | -4.7933 | 1.8633 |
| Tb927.10.6190 | 0.0000 | 0.0000 | 0.0000 | 11.5322 | 10.6848 | 15.9525 | -4.7773 | 1.8421 |
| Tb927.5.3950 | 0.0000 | 0.0000 | 0.0000 | 21.8713 | 5.0085 | 11.2099 | -4.7739 | 1.6881 |
| Tb927.11.430 | 0.0000 | 0.0000 | 0.0000 | 12.7251 | 14.3577 | 10.7787 | -4.7671 | 1.8379 |
| Tb927.7.3430 | 0.0000 | 0.0000 | 0.0000 | 3.5789 | 14.0238 | 20.2640 | -4.7662 | 1.6393 |
| Tb927.11.13270 | 0.0000 | 0.0000 | 18.9624 | 180.9356 | 146.2481 | 178.0649 | -4.7586 | 2.0127 |
| Tb927.7.4530 | 0.0000 | 0.0000 | 0.0000 | 13.5205 | 15.3594 | 8.6230 | -4.7538 | 1.7947 |
| Tb927.4.5440 | 0.0000 | 0.0000 | 0.0000 | 6.3626 | 16.6950 | 14.2279 | -4.7450 | 1.7292 |
| Tb927.11.3090 | 0.0000 | 0.0000 | 0.0000 | 7.5556 | 11.6865 | 17.6771 | -4.7294 | 1.7304 |

| | | | | | | | | |
|---|---|---|---|---|---|---|---|---|
| Tb927.7.5480 | 0.0000 | 0.0000 | 0.0000 | 20.2807 | 3.6729 | 12.9345 | -4.7273 | 1.6049 |
| Tb927.11.13980 | 0.0000 | 0.0000 | 0.0000 | 20.2807 | 13.6899 | 2.5869 | -4.7170 | 1.5412 |
| Tb927.11.2080 | 0.0000 | 0.0000 | 0.0000 | 9.5439 | 5.0085 | 21.9886 | -4.7129 | 1.6164 |
| Tb927.6.4020 | 0.0000 | 0.0000 | 0.0000 | 7.9532 | 14.0238 | 14.2279 | -4.7021 | 1.7221 |
| Tb927.4.970 | 0.0000 | 0.0000 | 0.0000 | 13.1228 | 14.3577 | 8.6230 | -4.6988 | 1.7275 |
| Tb927.3.5080 | 0.0000 | 4.8039 | 5.4178 | 83.5087 | 67.7817 | 109.9432 | -4.6933 | 6.3477 |
| Tb927.3.5660 | 0.0000 | 0.0000 | 2.7089 | 19.4854 | 22.0374 | 28.4559 | -4.6903 | 2.2924 |
| Tb927.11.13910 | 0.0000 | 0.0000 | 0.0000 | 15.1111 | 1.0017 | 19.8329 | -4.6893 | 1.3854 |
| Tb927.4.1780 | 0.0000 | 0.0000 | 0.0000 | 15.1111 | 7.6797 | 12.9345 | -4.6816 | 1.6935 |
| Tb927.3.4350 | 0.0000 | 0.0000 | 0.0000 | 11.1345 | 15.0255 | 9.4853 | -4.6805 | 1.7118 |
| Tb927.6.3680 | 0.0000 | 0.0000 | 0.0000 | 11.5322 | 17.0289 | 6.8984 | -4.6736 | 1.6593 |
| Tb927.11.13710 | 0.0000 | 0.0000 | 0.0000 | 13.1228 | 12.0204 | 10.3476 | -4.6734 | 1.7172 |
| Tb927.8.3850 | 0.0000 | 9.6079 | 5.4178 | 125.2631 | 146.2481 | 113.3924 | -4.6732 | 9.6013 |
| Tb927.3.4120 | 0.0000 | 0.0000 | 0.0000 | 7.1579 | 16.3611 | 11.6410 | -4.6607 | 1.6538 |
| Tb927.10.14800 | 0.0000 | 9.6079 | 0.0000 | 100.2105 | 74.4597 | 77.6070 | -4.6571 | 6.0681 |
| Tb927.11.5460 | 0.0000 | 0.0000 | 0.0000 | 19.0877 | 13.6899 | 2.1557 | -4.6516 | 1.4580 |
| Tb927.4.3640 | 0.0000 | 2.4020 | 2.7089 | 46.1286 | 34.0578 | 45.7019 | -4.6406 | 3.2033 |
| Tb927.10.6580 | 0.0000 | 0.0000 | 0.0000 | 15.5088 | 6.6780 | 12.5033 | -4.6390 | 1.6291 |
| Tb927.11.180 | 0.0000 | 0.0000 | 0.0000 | 14.3158 | 9.0153 | 11.2099 | -4.6335 | 1.6573 |
| Tb927.5.1040 | 0.0000 | 0.0000 | 0.0000 | 15.9064 | 10.3509 | 8.1918 | -4.6303 | 1.6349 |
| Tb927.11.6710 | 0.0000 | 0.0000 | 0.0000 | 23.4620 | 0.6678 | 10.3476 | -4.6299 | 1.2759 |
| Tb927.7.3660 | 0.0000 | 0.0000 | 0.0000 | 12.7251 | 5.3424 | 16.3837 | -4.6284 | 1.5835 |
| Tb927.10.15220 | 2.4619 | 0.0000 | 0.0000 | 27.0409 | 23.0391 | 16.8148 | -4.6263 | 2.1932 |
| Tb927.11.13600 | 0.0000 | 0.0000 | 0.0000 | 14.7134 | 5.0085 | 14.6591 | -4.6256 | 1.5757 |
| Tb927.9.7080 | 0.0000 | 0.0000 | 0.0000 | 12.3275 | 8.3475 | 13.3656 | -4.6120 | 1.6318 |
| Tb927.10.13930 | 2.4619 | 0.0000 | 0.0000 | 20.2807 | 17.6967 | 28.0247 | -4.6054 | 2.1673 |
| Tb927.4.3820 | 0.0000 | 0.0000 | 0.0000 | 10.7368 | 13.3560 | 9.4853 | -4.5940 | 1.6192 |
| Tb927.7.7010 | 0.0000 | 0.0000 | 0.0000 | 12.3275 | 13.6899 | 7.3295 | -4.5844 | 1.5869 |
| Tb927.11.5990 | 0.0000 | 0.0000 | 0.0000 | 12.3275 | 11.0187 | 9.9164 | -4.5798 | 1.6093 |
| Tb927.10.12080 | 0.0000 | 2.4020 | 0.0000 | 37.7778 | 17.0289 | 9.9164 | -4.5784 | 1.9679 |
| Tb927.11.11980 | 0.0000 | 0.0000 | 0.0000 | 13.5205 | 9.3492 | 10.3476 | -4.5773 | 1.5995 |
| Tb927.9.10570 | 2.4619 | 0.0000 | 8.1267 | 65.2163 | 66.7800 | 109.9432 | -4.5732 | 5.7603 |
| Tb927.11.1230 | 0.0000 | 0.0000 | 0.0000 | 12.3275 | 12.0204 | 8.6230 | -4.5675 | 1.5869 |
| Tb927.6.2520 | 0.0000 | 0.0000 | 0.0000 | 10.7368 | 14.3577 | 7.7607 | -4.5631 | 1.5684 |
| Tb927.3.2990 | 0.0000 | 0.0000 | 0.0000 | 24.6550 | 3.0051 | 5.1738 | -4.5600 | 1.3432 |
| Tb927.7.7320 | 4.9239 | 0.0000 | 13.5446 | 118.9005 | 160.2719 | 138.3991 | -4.5556 | 10.2539 |
| Tb927.5.3760 | 0.0000 | 0.0000 | 0.0000 | 13.9181 | 10.3509 | 8.1918 | -4.5447 | 1.5558 |
| Tb927.11.10070 | 0.0000 | 0.0000 | 0.0000 | 10.3392 | 19.0323 | 3.0180 | -4.5438 | 1.4025 |
| Tb927.7.2590 | 0.0000 | 0.0000 | 0.0000 | 11.1345 | 11.3526 | 9.9164 | -4.5422 | 1.5707 |
| Tb927.4.5090 | 0.0000 | 0.0000 | 0.0000 | 13.9181 | 9.3492 | 9.0541 | -4.5381 | 1.5518 |
| Tb927.11.9840 | 0.0000 | 2.4020 | 0.0000 | 25.8479 | 25.3764 | 11.6410 | -4.5374 | 2.0209 |
| Tb927.10.6630 | 0.0000 | 21.6177 | 0.0000 | 187.2982 | 139.5701 | 177.2026 | -4.5312 | 1.6922 |
| Tb927.9.7250 | 0.0000 | 0.0000 | 0.0000 | 7.5556 | 10.3509 | 14.2279 | -4.5293 | 1.5306 |
| Tb927.10.11910 | 0.0000 | 0.0000 | 0.0000 | 24.6550 | 3.0051 | 4.3115 | -4.5217 | 1.2954 |
| Tb927.11.620 | 0.0000 | 0.0000 | 0.0000 | 13.1228 | 4.3407 | 14.2279 | -4.5079 | 1.4437 |
| Tb927.11.5300 | 0.0000 | 0.0000 | 0.0000 | 12.7251 | 13.6899 | 5.1738 | -4.5066 | 1.4665 |
| Tb927.11.7940 | 0.0000 | 0.0000 | 0.0000 | 15.1111 | 13.0221 | 3.4492 | -4.5062 | 1.4066 |
| Tb927.3.1730 | 0.0000 | 0.0000 | 0.0000 | 20.6784 | 4.0068 | 6.8984 | -4.5039 | 1.3750 |
| Tb927.9.12790 | 0.0000 | 0.0000 | 0.0000 | 11.5322 | 8.6814 | 11.2099 | -4.4970 | 1.5164 |
| Tb927.3.1160 | 0.0000 | 0.0000 | 0.0000 | 13.5205 | 8.3475 | 9.4853 | -4.4939 | 1.5030 |
| Tb927.7.3580 | 0.0000 | 0.0000 | 0.0000 | 14.3158 | 9.6831 | 7.3295 | -4.4934 | 1.4891 |
| Tb927.10.11700 | 0.0000 | 0.0000 | 0.0000 | 16.7017 | 3.3390 | 11.2099 | -4.4879 | 1.3836 |
| Tb927.11.6070 | 0.0000 | 12.0099 | 0.0000 | 95.8362 | 102.8411 | 81.0562 | -4.4863 | 6.7433 |
| Tb927.11.5290 | 0.0000 | 0.0000 | 0.0000 | 8.7485 | 15.0255 | 7.3295 | -4.4844 | 1.4697 |
| Tb927.11.8850 | 0.0000 | 0.0000 | 0.0000 | 3.1813 | 23.0391 | 4.7426 | -4.4794 | 1.2826 |
| Tb927.11.16450 | 0.0000 | 0.0000 | 0.0000 | 14.7134 | 7.6797 | 8.6230 | -4.4783 | 1.4697 |
| Tb927.7.2400 | 0.0000 | 0.0000 | 0.0000 | 16.3041 | 1.3356 | 13.3656 | -4.4762 | 1.2590 |
| Tb927.10.11350 | 0.0000 | 0.0000 | 0.0000 | 18.6900 | 8.3475 | 3.8803 | -4.4745 | 1.3697 |
| Tb927.3.1970 | 0.0000 | 0.0000 | 0.0000 | 17.8947 | 1.3356 | 11.6410 | -4.4702 | 1.2498 |

| | | | | | | | | |
|---|---|---|---|---|---|---|---|---|
| Tb927.9.2160 | 0.0000 | 0.0000 | 0.0000 | 12.3275 | 0.6678 | 17.6771 | -4.4603 | 1.1750 |
| Tb927.3.4100 | 4.9239 | 0.0000 | 0.0000 | 35.3918 | 28.0476 | 46.5642 | -4.4531 | 2.7705 |
| Tb927.6.2590 | 0.0000 | 0.0000 | 0.0000 | 13.5205 | 1.0017 | 15.9525 | -4.4511 | 1.2131 |
| Tb927.7.4440 | 0.0000 | 0.0000 | 0.0000 | 17.0994 | 7.6797 | 5.6049 | -4.4490 | 1.3910 |
| Tb927.8.5680 | 0.0000 | 0.0000 | 0.0000 | 11.5322 | 10.0170 | 8.6230 | -4.4391 | 1.4542 |
| Tb927.10.2700 | 0.0000 | 0.0000 | 0.0000 | 11.9298 | 1.3356 | 16.8148 | -4.4321 | 1.2259 |
| Tb927.10.7450 | 0.0000 | 0.0000 | 0.0000 | 10.3392 | 14.3577 | 5.1738 | -4.4263 | 1.3880 |
| Tb927.11.12850 | 0.0000 | 0.0000 | 0.0000 | 5.9649 | 17.3628 | 6.4672 | -4.4231 | 1.3588 |
| Tb927.5.650 | 0.0000 | 0.0000 | 0.0000 | 9.1462 | 18.6984 | 1.7246 | -4.4126 | 1.2263 |
| Tb927.9.11070 | 0.0000 | 0.0000 | 0.0000 | 9.9415 | 7.0119 | 12.5033 | -4.4032 | 1.4025 |
| Tb927.10.260 | 0.0000 | 0.0000 | 0.0000 | 15.9064 | 7.0119 | 6.4672 | -4.4006 | 1.3625 |
| Tb927.3.3150 | 0.0000 | 0.0000 | 0.0000 | 12.3275 | 12.0204 | 4.7426 | -4.3876 | 1.3508 |
| Tb927.5.2750 | 0.0000 | 0.0000 | 0.0000 | 16.7017 | 4.6746 | 7.7607 | -4.3876 | 1.3198 |
| Tb927.11.5200 | 0.0000 | 0.0000 | 0.0000 | 8.7485 | 12.0204 | 8.1918 | -4.3807 | 1.3881 |
| Tb927.1.570 | 0.0000 | 2.4020 | 0.0000 | 25.0526 | 17.0289 | 14.2279 | -4.3774 | 1.8741 |
| Tb927.2.3080 | 0.0000 | 2.4020 | 0.0000 | 25.8479 | 12.6882 | 17.6771 | -4.3740 | 1.8546 |
| Tb927.7.5270 | 0.0000 | 0.0000 | 0.0000 | 7.9532 | 19.0323 | 1.7246 | -4.3702 | 1.1911 |
| Tb927.7.6150 | 0.0000 | 0.0000 | 0.0000 | 9.5439 | 8.0136 | 11.2099 | -4.3695 | 1.3836 |
| Tb927.10.16170 | 7.3858 | 0.0000 | 0.0000 | 51.6959 | 36.0612 | 67.6905 | -4.3678 | 3.7354 |
| Tb927.10.2600 | 0.0000 | 0.0000 | 0.0000 | 15.5088 | 7.0119 | 6.0361 | -4.3594 | 1.3198 |
| Tb927.11.12120 | 0.0000 | 4.8039 | 10.8357 | 118.5029 | 89.1512 | 103.4760 | -4.3555 | 7.8419 |
| Tb927.7.3360 | 0.0000 | 0.0000 | 0.0000 | 11.5322 | 13.0221 | 3.8803 | -4.3551 | 1.2966 |
| Tb927.11.435 | 0.0000 | 0.0000 | 2.7089 | 23.0643 | 3.3390 | 28.4559 | -4.3374 | 1.5741 |
| Tb927.10.13800 | 0.0000 | 0.0000 | 0.0000 | 12.3275 | 5.0085 | 10.7787 | -4.3356 | 1.3102 |
| Tb927.11.6470 | 0.0000 | 0.0000 | 0.0000 | 25.4503 | 2.0034 | 0.4311 | -4.3248 | 0.9553 |
| Tb927.11.16120 | 0.0000 | 0.0000 | 2.7089 | 17.8947 | 14.3577 | 21.1263 | -4.2993 | 1.8073 |
| Tb927.11.1430 | 0.0000 | 0.0000 | 0.0000 | 12.3275 | 7.6797 | 7.3295 | -4.2964 | 1.2985 |
| Tb927.8.1665 | 0.0000 | 0.0000 | 0.0000 | 11.5322 | 14.0238 | 1.7246 | -4.2957 | 1.1578 |
| Tb927.6.5010 | 0.0000 | 12.0099 | 0.0000 | 79.1345 | 85.8122 | 79.7627 | -4.2940 | 5.9583 |
| Tb927.11.16620 | 0.0000 | 0.0000 | 0.0000 | 3.9766 | 10.3509 | 12.9345 | -4.2924 | 1.2468 |
| Tb927.10.13890 | 0.0000 | 0.0000 | 0.0000 | 8.7485 | 9.3492 | 9.0541 | -4.2869 | 1.3053 |
| Tb927.4.360 | 0.0000 | 2.4020 | 0.0000 | 25.0526 | 14.0238 | 13.7968 | -4.2862 | 1.7526 |
| Tb927.11.9950 | 2.4619 | 0.0000 | 0.0000 | 14.7134 | 14.0238 | 24.1444 | -4.2855 | 1.7634 |
| Tb927.10.8820 | 0.0000 | 0.0000 | 0.0000 | 7.1579 | 13.0221 | 6.8984 | -4.2844 | 1.2764 |
| Tb927.9.2390 | 0.0000 | 0.0000 | 0.0000 | 10.3392 | 15.3594 | 1.2934 | -4.2806 | 1.1125 |
| Tb927.11.10490 | 0.0000 | 0.0000 | 0.0000 | 14.3158 | 5.3424 | 7.3295 | -4.2772 | 1.2476 |
| Tb927.4.2370 | 2.4619 | 0.0000 | 0.0000 | 33.4035 | 5.0085 | 13.7968 | -4.2669 | 1.5459 |
| Tb927.8.920 | 0.0000 | 0.0000 | 0.0000 | 3.9766 | 10.6848 | 12.0722 | -4.2644 | 1.2264 |
| Tb927.7.4180 | 0.0000 | 0.0000 | 0.0000 | 15.1111 | 0.3339 | 11.2099 | -4.2582 | 0.9874 |
| Tb927.6.2670 | 0.0000 | 2.4020 | 0.0000 | 29.4269 | 3.0051 | 19.4017 | -4.2560 | 1.4837 |
| Tb927.11.11630 | 4.9239 | 0.0000 | 0.0000 | 45.3333 | 18.0306 | 32.3362 | -4.2532 | 2.3576 |
| Tb927.7.6840 | 0.0000 | 0.0000 | 0.0000 | 4.7719 | 8.3475 | 13.3656 | -4.2501 | 1.2263 |
| Tb927.10.750 | 0.0000 | 0.0000 | 0.0000 | 12.3275 | 4.6746 | 9.4853 | -4.2497 | 1.2287 |
| Tb927.9.15930 | 0.0000 | 0.0000 | 0.0000 | 10.7368 | 6.6780 | 8.6230 | -4.2257 | 1.2382 |
| Tb927.6.3710 | 0.0000 | 0.0000 | 0.0000 | 11.1345 | 6.6780 | 8.1918 | -4.2239 | 1.2342 |
| Tb927.9.8680 | 0.0000 | 0.0000 | 0.0000 | 3.9766 | 12.3543 | 9.0541 | -4.1908 | 1.1667 |
| Tb927.10.13860 | 0.0000 | 0.0000 | 0.0000 | 10.3392 | 9.0153 | 6.0361 | -4.1906 | 1.2072 |
| Tb927.10.14680 | 0.0000 | 0.0000 | 0.0000 | 5.9649 | 10.3509 | 9.0541 | -4.1894 | 1.2056 |
| Tb927.11.3705 | 12.3097 | 7.2059 | 0.0000 | 97.8245 | 128.8853 | 138.3991 | -4.1889 | 9.0565 |
| Tb927.9.10550 | 0.0000 | 2.4020 | 0.0000 | 18.6900 | 13.0221 | 17.2460 | -4.1748 | 1.6603 |
| Tb927.10.7680 | 0.0000 | 0.0000 | 0.0000 | 4.7719 | 15.6933 | 4.3115 | -4.1575 | 1.1006 |
| Tb927.11.5840 | 0.0000 | 0.0000 | 2.7089 | 20.2807 | 11.6865 | 16.3837 | -4.1566 | 1.6318 |
| Tb927.10.13310 | 0.0000 | 2.4020 | 0.0000 | 16.3041 | 13.0221 | 18.5394 | -4.1421 | 1.6285 |
| Tb927.10.9230 | 0.0000 | 0.0000 | 0.0000 | 6.3626 | 1.3356 | 16.8148 | -4.1364 | 1.0023 |
| Tb927.11.12050 | 0.0000 | 0.0000 | 0.0000 | 10.7368 | 4.6746 | 9.0541 | -4.1352 | 1.1407 |
| Tb927.11.15520 | 0.0000 | 0.0000 | 0.0000 | 11.9298 | 4.3407 | 8.1918 | -4.1351 | 1.1288 |
| Tb927.10.3470 | 0.0000 | 0.0000 | 0.0000 | 13.1228 | 6.3441 | 4.7426 | -4.1213 | 1.1110 |
| Tb927.10.7430 | 0.0000 | 0.0000 | 2.7089 | 13.9181 | 25.3764 | 7.7607 | -4.1207 | 1.5186 |
| Tb927.7.1670 | 0.0000 | 0.0000 | 0.0000 | 6.3626 | 8.3475 | 9.4853 | -4.1203 | 1.1502 |

| | | | | | | | | |
|---|---|---|---|---|---|---|---|---|
| Tb927.11.11140 | 0.0000 | 0.0000 | 0.0000 | 7.5556 | 5.0085 | 11.6410 | -4.1194 | 1.1273 |
| Tb927.8.6360 | 0.0000 | 2.4020 | 0.0000 | 23.8596 | 10.0170 | 12.9345 | -4.1100 | 1.5441 |
| Tb927.11.5010 | 0.0000 | 9.6079 | 0.0000 | 63.2280 | 52.0884 | 56.0495 | -4.1025 | 4.2190 |
| Tb927.5.3710 | 0.0000 | 0.0000 | 2.7089 | 13.1228 | 23.7069 | 9.4853 | -4.0976 | 1.5283 |
| Tb927.5.4050 | 0.0000 | 0.0000 | 0.0000 | 7.9532 | 12.3543 | 3.4492 | -4.0962 | 1.0744 |
| Tb927.10.4520 | 0.0000 | 0.0000 | 2.7089 | 15.9064 | 12.6882 | 17.6771 | -4.0933 | 1.5820 |
| Tb927.11.14160 | 0.0000 | 0.0000 | 13.5446 | 85.4970 | 68.4495 | 63.8102 | -4.0875 | 5.0618 |
| Tb927.11.6780 | 0.0000 | 0.0000 | 2.7089 | 17.0994 | 19.7001 | 9.0541 | -4.0825 | 1.5318 |
| Tb927.10.6490 | 0.0000 | 2.4020 | 0.0000 | 14.3158 | 10.3509 | 21.1263 | -4.0775 | 1.5342 |
| Tb927.11.2620 | 0.0000 | 0.0000 | 0.0000 | 5.9649 | 15.0255 | 2.1557 | -4.0595 | 0.9920 |
| Tb927.2.4280 | 0.0000 | 0.0000 | 0.0000 | 13.1228 | 1.0017 | 9.0541 | -4.0565 | 0.9492 |
| Tb927.9.15110 | 0.0000 | 0.0000 | 0.0000 | 3.9766 | 13.0221 | 6.0361 | -4.0516 | 1.0432 |
| Tb927.8.2550 | 2.4619 | 0.0000 | 0.0000 | 21.4737 | 3.6729 | 19.8329 | -4.0510 | 1.3678 |
| Tb927.4.850 | 0.0000 | 0.0000 | 0.0000 | 9.1462 | 4.0068 | 9.9164 | -4.0500 | 1.0628 |
| Tb927.6.3300 | 0.0000 | 2.4020 | 0.0000 | 27.8362 | 7.6797 | 9.0541 | -4.0393 | 1.3995 |
| Tb927.11.2010 | 0.0000 | 0.0000 | 0.0000 | 7.5556 | 0.6678 | 14.6591 | -4.0372 | 0.9018 |
| Tb927.11.9970 | 2.4619 | 0.0000 | 0.0000 | 11.1345 | 14.6916 | 18.5394 | -4.0329 | 1.5099 |
| Tb927.4.3930 | 0.0000 | 0.0000 | 0.0000 | 9.1462 | 3.6729 | 9.9164 | -4.0289 | 1.0410 |
| Tb927.4.1670 | 2.4619 | 0.0000 | 0.0000 | 6.3626 | 19.7001 | 18.1083 | -4.0276 | 1.4309 |
| Tb927.10.12360 | 0.0000 | 0.0000 | 0.0000 | 11.5322 | 10.6848 | 0.4311 | -4.0268 | 0.8748 |
| Tb927.9.7190 | 0.0000 | 0.0000 | 0.0000 | 4.7719 | 8.3475 | 9.4853 | -4.0223 | 1.0540 |
| Tb927.5.1320 | 0.0000 | 0.0000 | 0.0000 | 2.7836 | 7.6797 | 12.0722 | -4.0172 | 1.0036 |
| Tb927.11.9500 | 0.0000 | 0.0000 | 0.0000 | 13.5205 | 0.3339 | 8.6230 | -4.0123 | 0.8472 |
| Tb927.10.9970 | 0.0000 | 0.0000 | 0.0000 | 9.1462 | 4.6746 | 8.6230 | -4.0108 | 1.0450 |
| Tb927.9.8580 | 0.0000 | 0.0000 | 2.7089 | 5.9649 | 23.3730 | 14.2279 | -4.0088 | 1.3943 |
| Tb927.9.15170 | 0.0000 | 0.0000 | 0.0000 | 4.7719 | 10.6848 | 6.8984 | -4.0076 | 1.0360 |
| Tb927.9.2110 | 0.0000 | 0.0000 | 0.0000 | 7.9532 | 8.3475 | 6.0361 | -4.0058 | 1.0540 |
| Tb927.1.3390 | 0.0000 | 0.0000 | 0.0000 | 13.9181 | 3.6729 | 4.7426 | -4.0042 | 0.9896 |
| Tb927.7.5470 | 0.0000 | 0.0000 | 0.0000 | 13.5205 | 8.3475 | 0.4311 | -4.0039 | 0.8574 |
| Tb927.11.12460 | 0.0000 | 4.8039 | 0.0000 | 23.4620 | 31.0527 | 25.4378 | -4.0025 | 2.1054 |
| Tb927.4.1020 | 0.0000 | 12.0099 | 0.0000 | 75.9532 | 59.4342 | 63.3790 | -3.9965 | 4.6999 |
