## Supplementary material for "Forward genetic analysis of anti-trypanosomal nitroaromatic drugs reveals novel genes and pathways of survival": CPW2_Absent: ORFs missing from TbIEL after 2 weeks of passage

| GENE ID | CP_W2_R1_+Dox | CP_W2_R2_+Dox | CP_W2_R3_+Dox | IEL_R1_2024 | IEL_R2_2024 | IEL_R3_2024 | Log2FC (CP/IEL) | -Log10 (Deseq_padj) |
| --- | --- | --- | --- | --- | --- | --- | --- | --- |
| Tb927.4.3560 | 0.0000 | 0.0000 | 0.0000 | 388.6043 | 343.3791 | 265.1112 | -9.3833 | 12.5191 |
| Tb927.7.6750 | 0.0000 | 0.0000 | 0.0000 | 264.7068 | 261.1529 | 283.3673 | -9.0817 | 11.8750 |
| Tb927.4.5310 | 0.0000 | 0.0000 | 0.0000 | 238.9714 | 207.8753 | 217.4864 | -8.7971 | 11.0268 |
| Tb927.10.12740 | 0.0000 | 0.0000 | 0.0000 | 199.2654 | 188.4736 | 238.9176 | -8.7126 | 10.7180 |
| Tb927.4.4770 | 0.0000 | 2.3796 | 0.0000 | 340.8100 | 343.9951 | 388.9356 | -8.5279 | 10.5088 |
| Tb927.7.2670 | 0.0000 | 0.0000 | 0.0000 | 210.6625 | 174.6152 | 155.9711 | -8.5017 | 10.0901 |
| Tb927.9.9520 | 0.0000 | 0.0000 | 0.0000 | 200.7360 | 130.2685 | 152.3992 | -8.3382 | 9.5115 |
| Tb927.10.15440 | 3.3218 | 2.3796 | 0.0000 | 542.6489 | 420.9859 | 454.4196 | -8.0467 | 12.3882 |
| Tb927.11.11520 | 0.0000 | 0.0000 | 0.0000 | 135.2946 | 131.5004 | 122.2369 | -8.0254 | 8.9176 |
| Tb927.8.1930 | 0.0000 | 0.0000 | 0.0000 | 101.4709 | 122.8774 | 130.9681 | -7.8944 | 8.4883 |
| Tb927.3.4830 | 0.0000 | 2.3796 | 0.0000 | 220.2213 | 190.6293 | 238.5207 | -7.8022 | 8.6016 |
| Tb927.11.14910 | 0.0000 | 0.0000 | 0.0000 | 103.3092 | 103.4757 | 101.5995 | -7.6901 | 8.0373 |
| Tb927.3.5655 | 0.0000 | 0.0000 | 0.0000 | 111.7651 | 72.9873 | 105.9651 | -7.6043 | 7.5965 |
| Tb927.11.950 | 0.0000 | 4.7593 | 0.0000 | 330.8835 | 358.4693 | 345.6764 | -7.5972 | 11.0159 |
| Tb927.10.12330 | 0.0000 | 0.0000 | 0.0000 | 115.8092 | 76.6829 | 96.4401 | -7.5956 | 7.6084 |
| Tb927.11.14220 | 0.0000 | 0.0000 | 0.0000 | 83.4562 | 126.5729 | 78.5809 | -7.5953 | 7.5046 |
| Tb927.4.3430 | 0.0000 | 0.0000 | 0.0000 | 118.3828 | 92.0810 | 62.3091 | -7.5134 | 7.2081 |
| Tb927.11.6070 | 0.0000 | 0.0000 | 0.0000 | 88.6032 | 94.8527 | 74.6121 | -7.4336 | 7.3211 |
| Tb927.6.2120 | 3.3218 | 0.0000 | 0.0000 | 142.6475 | 163.2206 | 176.2116 | -7.3727 | 7.5701 |
| Tb927.11.13270 | 0.0000 | 0.0000 | 2.5070 | 167.2800 | 134.8879 | 163.9086 | -7.3237 | 7.4459 |
| Tb927.7.4980 | 0.0000 | 0.0000 | 0.0000 | 75.7356 | 66.5201 | 93.2652 | -7.3006 | 6.9446 |
| Tb927.2.5000 | 0.0000 | 0.0000 | 0.0000 | 73.1620 | 67.7519 | 92.8683 | -7.2899 | 6.9296 |
| Tb927.1.820 | 0.0000 | 0.0000 | 0.0000 | 90.0738 | 67.4440 | 72.2309 | -7.2652 | 6.8863 |
| Tb927.10.15190 | 0.0000 | 0.0000 | 0.0000 | 75.0003 | 60.6688 | 90.4870 | -7.2419 | 6.7726 |
| Tb927.6.5010 | 0.0000 | 0.0000 | 0.0000 | 73.1620 | 79.1466 | 73.4215 | -7.2401 | 6.9128 |
| Tb927.9.10570 | 0.0000 | 0.0000 | 0.0000 | 60.2943 | 61.5927 | 101.2026 | -7.2222 | 6.5629 |
| Tb927.4.5230 | 0.0000 | 0.0000 | 0.0000 | 77.5738 | 70.5236 | 73.0246 | -7.2101 | 6.8350 |
| Tb927.7.1770 | 0.0000 | 0.0000 | 0.0000 | 96.3239 | 67.7519 | 53.9747 | -7.1901 | 6.5039 |
| Tb927.11.14950 | 0.0000 | 0.0000 | 0.0000 | 59.1914 | 89.9253 | 65.4840 | -7.1677 | 6.5629 |
| Tb927.3.740 | 6.6435 | 0.0000 | 0.0000 | 225.3684 | 273.4715 | 259.5550 | -7.1368 | 9.5787 |
| Tb927.10.5870 | 0.0000 | 0.0000 | 0.0000 | 75.0003 | 75.4510 | 57.5466 | -7.1224 | 6.5529 |
| Tb927.2.4590 | 0.0000 | 0.0000 | 0.0000 | 49.2649 | 92.6970 | 64.2934 | -7.1106 | 6.2678 |
| Tb927.3.2240 | 0.0000 | 0.0000 | 0.0000 | 98.5297 | 45.8865 | 58.7372 | -7.0874 | 6.0729 |
| Tb927.11.14160 | 0.0000 | 0.0000 | 0.0000 | 79.0444 | 63.1325 | 58.7372 | -7.0719 | 6.4244 |
| Tb927.3.4450 | 0.0000 | 0.0000 | 0.0000 | 55.8825 | 72.6794 | 64.6903 | -7.0162 | 6.3178 |
| Tb927.8.1920 | 0.0000 | 0.0000 | 0.0000 | 83.8238 | 53.8936 | 53.9747 | -7.0039 | 6.1202 |
| Tb927.6.5070 | 0.0000 | 0.0000 | 0.0000 | 46.3237 | 87.4616 | 56.7528 | -6.9963 | 5.9902 |

| | | | | | | | | |
|---|---|---|---|---|---|---|---|---|
| Tb927.4.1020 | 0.0000 | 0.0000 | 0.0000 | 70.2208 | 54.8175 | 58.3403 | -6.9399 | 6.1351 |
| Tb927.8.3850 | 0.0000 | 2.3796 | 0.0000 | 115.8092 | 134.8879 | 104.3776 | -6.9322 | 6.5616 |
| Tb927.3.2020 | 0.0000 | 0.0000 | 0.0000 | 75.3679 | 45.8865 | 60.3247 | -6.9254 | 5.9640 |
| Tb927.10.6990 | 0.0000 | 0.0000 | 0.0000 | 81.2503 | 41.8830 | 58.3403 | -6.9245 | 5.8263 |
| Tb927.8.1310 | 0.0000 | 0.0000 | 0.0000 | 55.8825 | 56.9732 | 62.3091 | -6.8739 | 6.0349 |
| Tb927.10.14550 | 0.0000 | 0.0000 | 0.0000 | 63.2355 | 39.7273 | 71.4371 | -6.8668 | 5.7452 |
| Tb927.11.3705 | 0.0000 | 2.3796 | 0.0000 | 90.4415 | 118.8739 | 127.3962 | -6.8551 | 6.3405 |
| Tb927.3.3180 | 6.6435 | 2.3796 | 0.0000 | 301.1040 | 292.8732 | 325.8327 | -6.8338 | 13.1174 |
| Tb927.9.12160 | 0.0000 | 0.0000 | 0.0000 | 62.1326 | 59.1290 | 43.2592 | -6.7841 | 5.7109 |
| Tb927.9.11580 | 0.0000 | 0.0000 | 0.0000 | 48.5296 | 51.1219 | 61.9122 | -6.7571 | 5.7127 |
| Tb927.11.16220 | 0.0000 | 0.0000 | 0.0000 | 87.1327 | 35.1078 | 36.1154 | -6.7282 | 5.0489 |
| Tb927.11.5010 | 0.0000 | 0.0000 | 0.0000 | 58.4561 | 48.0423 | 51.5935 | -6.7259 | 5.6623 |
| Tb927.10.15410 | 0.0000 | 0.0000 | 0.0000 | 69.1179 | 35.4158 | 52.3872 | -6.7147 | 5.3653 |
| Tb927.9.4680 | 0.0000 | 0.0000 | 0.0000 | 65.0738 | 57.5891 | 29.7655 | -6.6741 | 5.1773 |
| Tb927.8.3020 | 0.0000 | 0.0000 | 0.0000 | 61.3973 | 56.0493 | 33.3373 | -6.6585 | 5.2685 |
| Tb927.11.2460 | 0.0000 | 2.3796 | 0.0000 | 93.3827 | 97.6244 | 101.9964 | -6.6544 | 6.0115 |
| Tb927.9.11600 | 0.0000 | 0.0000 | 0.0000 | 39.7060 | 55.1254 | 55.5622 | -6.6542 | 5.4231 |
| Tb927.9.11100 | 0.0000 | 0.0000 | 0.0000 | 47.0590 | 66.8280 | 34.9248 | -6.6399 | 5.2261 |
| Tb927.9.3360 | 0.0000 | 2.3796 | 0.0000 | 106.2504 | 84.9979 | 93.6620 | -6.6138 | 5.8815 |
| Tb927.9.6870 | 3.3218 | 0.0000 | 0.0000 | 105.5151 | 78.2227 | 99.2183 | -6.6036 | 5.8263 |
| Tb927.10.8110 | 0.0000 | 0.0000 | 0.0000 | 37.8678 | 46.1945 | 59.9278 | -6.5909 | 5.2492 |
| Tb927.11.5855 | 0.0000 | 0.0000 | 0.0000 | 65.8090 | 38.8034 | 38.4967 | -6.5823 | 5.1214 |
| Tb927.7.2050 | 0.0000 | 0.0000 | 0.0000 | 49.6325 | 39.4193 | 53.5779 | -6.5770 | 5.2907 |
| Tb927.10.5130 | 0.0000 | 0.0000 | 0.0000 | 54.7796 | 45.2706 | 42.0685 | -6.5725 | 5.2954 |
| Tb927.11.8800 | 0.0000 | 0.0000 | 0.0000 | 38.2354 | 40.6512 | 59.1341 | -6.5296 | 5.1111 |
| Tb927.8.6440 | 0.0000 | 0.0000 | 0.0000 | 60.6620 | 39.1113 | 34.5280 | -6.4908 | 4.9460 |
| Tb927.3.4500 | 0.0000 | 2.3796 | 2.5070 | 173.5300 | 156.7533 | 140.4930 | -6.4623 | 7.5753 |
| Tb927.11.9405 | 0.0000 | 0.0000 | 0.0000 | 45.2207 | 33.5680 | 51.5935 | -6.4473 | 4.9584 |
| Tb927.11.3280 | 0.0000 | 0.0000 | 0.0000 | 47.4266 | 43.4228 | 38.8936 | -6.4412 | 5.0454 |
| Tb927.10.12640 | 0.0000 | 0.0000 | 0.0000 | 47.7943 | 21.8654 | 58.3403 | -6.4203 | 4.5094 |
| Tb927.11.5230 | 0.0000 | 0.0000 | 0.0000 | 69.4855 | 37.8795 | 18.2562 | -6.3947 | 4.2011 |
| Tb927.11.11940 | 0.0000 | 0.0000 | 0.0000 | 38.9707 | 50.5060 | 33.3373 | -6.3627 | 4.7840 |
| Tb927.10.14900 | 0.0000 | 2.3796 | 0.0000 | 101.8386 | 67.1360 | 69.8497 | -6.3593 | 5.2498 |
| Tb927.10.5070 | 0.0000 | 0.0000 | 2.5070 | 78.6767 | 99.7801 | 57.1497 | -6.3409 | 5.1669 |
| Tb927.6.3140 | 0.0000 | 0.0000 | 2.5070 | 59.9267 | 82.8421 | 92.8683 | -6.3400 | 5.2299 |
| Tb927.10.14800 | 3.3218 | 0.0000 | 0.0000 | 92.6474 | 68.6758 | 71.4371 | -6.3222 | 5.2499 |
| Tb927.11.12980 | 3.3218 | 2.3796 | 0.0000 | 127.5740 | 129.3446 | 172.6398 | -6.3210 | 7.1453 |
| Tb927.6.4960 | 0.0000 | 0.0000 | 0.0000 | 49.2649 | 27.7167 | 39.2904 | -6.2821 | 4.5279 |
| Tb927.10.5630 | 0.0000 | 0.0000 | 0.0000 | 44.4854 | 44.6547 | 25.7967 | -6.2670 | 4.4739 |

| | | | | | | | | |
|---|---|---|---|---|---|---|---|---|
| Tb927.4.890 | 6.6435 | 0.0000 | 0.0000 | 127.2063 | 148.1304 | 136.1274 | -6.2494 | 7.0960 |
| Tb927.11.6330 | 0.0000 | 0.0000 | 0.0000 | 52.5737 | 19.4017 | 41.2748 | -6.2438 | 4.1704 |
| Tb927.9.4290 | 0.0000 | 0.0000 | 0.0000 | 37.5001 | 38.4954 | 36.9092 | -6.2406 | 4.6354 |
| Tb927.11.8470 | 16.6089 | 4.7593 | 0.0000 | 528.3106 | 408.6674 | 456.8008 | -6.2027 | 23.4518 |
| Tb927.11.2465 | 0.0000 | 0.0000 | 0.0000 | 46.6913 | 40.9591 | 22.2249 | -6.2019 | 4.2498 |
| Tb927.9.9320 | 9.9653 | 0.0000 | 2.5070 | 327.9423 | 254.6857 | 214.7083 | -6.2012 | 13.2267 |
| Tb927.5.800 | 0.0000 | 4.7593 | 0.0000 | 111.0298 | 158.2932 | 121.8400 | -6.1997 | 6.7287 |
| Tb927.5.3470 | 0.0000 | 0.0000 | 0.0000 | 40.0737 | 21.8654 | 46.4341 | -6.1802 | 4.2034 |
| Tb927.4.3190 | 0.0000 | 0.0000 | 0.0000 | 32.3531 | 42.8069 | 32.5436 | -6.1731 | 4.4266 |
| Tb927.11.8120 | 0.0000 | 0.0000 | 0.0000 | 54.4120 | 28.3326 | 24.6061 | -6.1676 | 4.1126 |
| Tb927.10.16030 | 0.0000 | 0.0000 | 0.0000 | 34.5589 | 48.9662 | 23.4155 | -6.1634 | 4.1946 |
| Tb927.10.7120 | 0.0000 | 0.0000 | 2.5070 | 81.2503 | 69.2918 | 57.5466 | -6.1610 | 4.9307 |
| Tb927.1.1100 | 3.3218 | 2.3796 | 0.0000 | 147.7946 | 119.7977 | 115.8869 | -6.1578 | 6.7871 |
| Tb927.4.3620 | 0.0000 | 2.3796 | 2.5070 | 98.1621 | 149.6702 | 131.3650 | -6.1526 | 6.6064 |
| Tb927.10.8960 | 0.0000 | 0.0000 | 0.0000 | 43.0149 | 25.5610 | 35.7186 | -6.1253 | 4.2454 |
| Tb927.3.1010 | 0.0000 | 0.0000 | 0.0000 | 38.6031 | 40.9591 | 24.2093 | -6.1196 | 4.2106 |
| Tb927.10.330 | 0.0000 | 0.0000 | 0.0000 | 45.9560 | 35.7237 | 21.0343 | -6.1045 | 4.0570 |
| Tb927.11.8090 | 3.3218 | 0.0000 | 5.0141 | 215.8096 | 140.1233 | 190.4990 | -6.0832 | 9.5400 |
| Tb927.4.1380 | 0.0000 | 0.0000 | 0.0000 | 32.7207 | 36.0317 | 31.3530 | -6.0672 | 4.2613 |
| Tb927.10.4900 | 0.0000 | 0.0000 | 0.0000 | 26.4707 | 19.7097 | 53.9747 | -6.0662 | 3.7992 |
| Tb927.3.5250 | 0.0000 | 0.0000 | 2.5070 | 40.8090 | 82.8421 | 71.0403 | -6.0652 | 4.5313 |
| Tb927.9.10430 | 0.0000 | 0.0000 | 0.0000 | 33.4560 | 38.8034 | 26.1936 | -6.0436 | 4.1428 |
| Tb927.9.10280 | 0.0000 | 0.0000 | 0.0000 | 30.8825 | 36.3397 | 30.9561 | -6.0392 | 4.1970 |
| Tb927.11.8750 | 0.0000 | 0.0000 | 0.0000 | 33.8236 | 42.4989 | 21.4311 | -6.0337 | 3.9806 |
| Tb927.10.9840 | 0.0000 | 0.0000 | 0.0000 | 40.4413 | 29.5645 | 27.7811 | -6.0330 | 4.1162 |
| Tb927.11.760 | 0.0000 | 0.0000 | 0.0000 | 24.6324 | 20.6335 | 51.9904 | -6.0239 | 3.7579 |
| Tb927.7.3700 | 43.1830 | 0.0000 | 2.5070 | 929.4149 | 962.6935 | 996.1513 | -6.0136 | 3.4543 |
| Tb927.9.9780 | 0.0000 | 0.0000 | 0.0000 | 36.7648 | 26.7928 | 31.7498 | -5.9956 | 4.0778 |
| Tb927.10.12530 | 0.0000 | 0.0000 | 0.0000 | 41.5443 | 21.5574 | 32.1467 | -5.9943 | 3.9224 |
| Tb927.10.13220 | 0.0000 | 0.0000 | 0.0000 | 36.0295 | 27.7167 | 30.9561 | -5.9865 | 4.0761 |
| Tb927.10.4860 | 0.0000 | 9.5186 | 0.0000 | 239.7067 | 222.9655 | 211.1364 | -5.9842 | 12.5378 |
| Tb927.11.9295 | 0.0000 | 0.0000 | 0.0000 | 18.7501 | 40.0352 | 34.5280 | -5.9660 | 3.8011 |
| Tb927.6.1800 | 3.3218 | 0.0000 | 0.0000 | 47.7943 | 63.4405 | 69.4528 | -5.9570 | 4.5196 |
| Tb927.9.13510 | 13.2871 | 0.0000 | 0.0000 | 216.5449 | 238.9796 | 215.1052 | -5.9484 | 12.5128 |
| Tb927.5.4440 | 0.0000 | 2.3796 | 0.0000 | 66.5443 | 52.9697 | 57.5466 | -5.9275 | 4.5168 |
| Tb927.11.11630 | 0.0000 | 0.0000 | 0.0000 | 41.9119 | 16.6300 | 29.7655 | -5.8850 | 3.5766 |
| Tb927.10.11220 | 0.0000 | 0.0000 | 0.0000 | 30.8825 | 33.5680 | 23.4155 | -5.8794 | 3.8317 |
| Tb927.11.11120 | 0.0000 | 0.0000 | 0.0000 | 38.2354 | 21.8654 | 26.5905 | -5.8588 | 3.7144 |
| Tb927.8.5880 | 0.0000 | 0.0000 | 0.0000 | 20.2207 | 32.0282 | 33.7342 | -5.8476 | 3.7068 |

| | | | | | | | | |
|---|---|---|---|---|---|---|---|---|
| Tb927.11.8890 | 0.0000 | 9.5186 | 2.5070 | 259.1921 | 207.2593 | 252.4112 | -5.7565 | 14.0554 |
| Tb927.11.3520 | 0.0000 | 0.0000 | 0.0000 | 25.7354 | 16.0141 | 38.0998 | -5.7393 | 3.3583 |
| Tb927.7.6465 | 0.0000 | 0.0000 | 0.0000 | 22.4265 | 22.4813 | 34.5280 | -5.7324 | 3.5154 |
| Tb927.11.9320 | 0.0000 | 0.0000 | 0.0000 | 28.6766 | 24.9450 | 24.2093 | -5.7037 | 3.5534 |
| Tb927.11.550 | 0.0000 | 7.1389 | 0.0000 | 120.5886 | 140.4313 | 153.5899 | -5.7004 | 8.2496 |
| Tb927.11.14880 | 0.0000 | 0.0000 | 0.0000 | 18.0148 | 23.7132 | 35.7186 | -5.6960 | 3.3659 |
| Tb927.5.1770 | 0.0000 | 0.0000 | 0.0000 | 23.5295 | 29.5645 | 24.2093 | -5.6945 | 3.5243 |
| Tb927.9.12360 | 3.3218 | 0.0000 | 0.0000 | 70.9561 | 39.1113 | 40.4810 | -5.6935 | 3.9030 |
| Tb927.9.12390 | 0.0000 | 2.3796 | 0.0000 | 43.7501 | 46.1945 | 59.5310 | -5.6830 | 4.0436 |
| Tb927.11.2110 | 0.0000 | 0.0000 | 0.0000 | 30.8825 | 22.1734 | 23.4155 | -5.6781 | 3.4674 |
| Tb927.10.14650 | 0.0000 | 0.0000 | 0.0000 | 28.6766 | 34.4919 | 12.6999 | -5.6682 | 3.1501 |
| Tb927.7.6630 | 0.0000 | 2.3796 | 0.0000 | 48.1619 | 56.6653 | 42.8623 | -5.6668 | 4.0307 |
| Tb927.11.2740 | 0.0000 | 0.0000 | 0.0000 | 20.9560 | 34.4919 | 20.2405 | -5.6647 | 3.3473 |
| Tb927.10.12990 | 0.0000 | 2.3796 | 0.0000 | 62.5002 | 52.3538 | 32.5436 | -5.6638 | 3.8660 |
| Tb927.10.15960 | 0.0000 | 0.0000 | 5.0141 | 100.0003 | 98.5483 | 71.8340 | -5.6634 | 5.4231 |
| Tb927.3.2590 | 0.0000 | 2.3796 | 0.0000 | 63.9708 | 39.7273 | 42.4654 | -5.6508 | 3.9076 |
| Tb927.4.3400 | 0.0000 | 0.0000 | 0.0000 | 34.9266 | 16.6300 | 23.4155 | -5.6490 | 3.2576 |
| Tb927.7.4390 | 0.0000 | 0.0000 | 0.0000 | 20.2207 | 25.5610 | 28.9717 | -5.6454 | 3.4059 |
| Tb927.8.4280 | 0.0000 | 0.0000 | 0.0000 | 30.8825 | 18.1698 | 25.0030 | -5.6313 | 3.3246 |
| Tb927.11.570 | 0.0000 | 0.0000 | 0.0000 | 29.7795 | 24.6371 | 19.0499 | -5.6208 | 3.3360 |
| Tb927.9.9690 | 0.0000 | 0.0000 | 0.0000 | 40.8090 | 10.4708 | 22.2249 | -5.6203 | 2.8979 |
| Tb927.10.5760 | 0.0000 | 2.3796 | 0.0000 | 59.1914 | 32.3362 | 48.0216 | -5.5835 | 3.7606 |
| Tb927.11.410 | 0.0000 | 0.0000 | 0.0000 | 21.3236 | 20.3256 | 29.7655 | -5.5789 | 3.2661 |
| Tb927.8.5150 | 0.0000 | 0.0000 | 0.0000 | 19.1177 | 36.6476 | 15.4780 | -5.5778 | 3.0464 |
| Tb927.8.1890 | 0.0000 | 0.0000 | 0.0000 | 27.2060 | 17.8619 | 25.7967 | -5.5677 | 3.2374 |
| Tb927.11.8730 | 0.0000 | 0.0000 | 0.0000 | 26.4707 | 29.2565 | 14.6843 | -5.5603 | 3.1163 |
| Tb927.11.4810 | 3.3218 | 0.0000 | 0.0000 | 42.6472 | 66.8280 | 27.3842 | -5.5576 | 3.5741 |
| Tb927.9.1790 | 0.0000 | 0.0000 | 0.0000 | 36.3972 | 18.1698 | 15.4780 | -5.5516 | 2.9991 |
| Tb927.9.11410 | 0.0000 | 0.0000 | 0.0000 | 29.7795 | 14.7822 | 25.3999 | -5.5490 | 3.1023 |
| Tb927.4.4390 | 0.0000 | 0.0000 | 0.0000 | 12.1324 | 39.1113 | 18.2562 | -5.5420 | 2.8403 |
| Tb927.7.3940 | 9.9653 | 0.0000 | 0.0000 | 141.1770 | 139.5074 | 101.2026 | -5.5420 | 7.6450 |
| Tb927.8.6950 | 3.3218 | 0.0000 | 0.0000 | 55.5149 | 53.8936 | 25.3999 | -5.5354 | 3.5644 |
| Tb927.3.2190 | 0.0000 | 0.0000 | 2.5070 | 63.6032 | 23.4052 | 46.0373 | -5.5145 | 3.4530 |
| Tb927.10.3660 | 0.0000 | 0.0000 | 0.0000 | 27.5736 | 6.7752 | 33.7342 | -5.5092 | 2.6094 |
| Tb927.11.16470 | 0.0000 | 0.0000 | 0.0000 | 30.1472 | 27.4087 | 9.5250 | -5.4903 | 2.7756 |
| Tb927.1.4160 | 0.0000 | 0.0000 | 2.5070 | 45.9560 | 59.1290 | 25.3999 | -5.4887 | 3.4924 |
| Tb927.4.790 | 0.0000 | 0.0000 | 5.0141 | 75.7356 | 82.5342 | 78.1840 | -5.4694 | 5.1175 |
| Tb927.3.1610 | 9.9653 | 0.0000 | 2.5070 | 158.4564 | 158.6011 | 162.3211 | -5.4678 | 10.3063 |
| Tb927.11.7480 | 0.0000 | 0.0000 | 0.0000 | 46.3237 | 6.4672 | 12.3031 | -5.4453 | 2.3005 |

| | | | | | | | | |
|---|---|---|---|---|---|---|---|---|
| Tb927.10.2970 | 0.0000 | 0.0000 | 0.0000 | 11.0294 | 26.1769 | 27.7811 | -5.4437 | 2.8087 |
| Tb927.10.12610 | 0.0000 | 0.0000 | 0.0000 | 23.5295 | 23.7132 | 17.4624 | -5.4378 | 3.0396 |
| Tb927.9.10630 | 0.0000 | 0.0000 | 0.0000 | 35.2942 | 14.4743 | 14.6843 | -5.4313 | 2.7465 |
| Tb927.10.7925 | 0.0000 | 0.0000 | 0.0000 | 32.7207 | 12.9345 | 18.6530 | -5.4277 | 2.7981 |
| Tb927.11.8460 | 0.0000 | 0.0000 | 5.0141 | 58.0884 | 79.1466 | 90.4870 | -5.4162 | 4.8239 |
| Tb927.10.15940 | 0.0000 | 4.7593 | 0.0000 | 63.6032 | 72.6794 | 88.5027 | -5.4035 | 4.8494 |
| Tb927.10.6130 | 0.0000 | 0.0000 | 0.0000 | 25.0001 | 18.4778 | 19.4468 | -5.3968 | 2.9745 |
| Tb927.9.3410 | 3.3218 | 0.0000 | 0.0000 | 59.1914 | 32.3362 | 30.9561 | -5.3959 | 3.3948 |
| Tb927.11.11240 | 0.0000 | 0.0000 | 0.0000 | 20.5883 | 36.0317 | 5.9531 | -5.3907 | 2.3858 |
| Tb927.3.1940 | 0.0000 | 0.0000 | 0.0000 | 19.1177 | 20.9415 | 22.2249 | -5.3822 | 2.9787 |
| Tb927.10.8375 | 0.0000 | 0.0000 | 0.0000 | 21.6913 | 35.4158 | 4.3656 | -5.3650 | 2.2432 |
| Tb927.6.4330 | 0.0000 | 0.0000 | 0.0000 | 25.7354 | 11.3946 | 23.0186 | -5.3308 | 2.6930 |
| Tb927.4.3640 | 0.0000 | 2.3796 | 0.0000 | 42.6472 | 31.4123 | 42.0685 | -5.3186 | 3.4298 |
| Tb927.7.4090 | 0.0000 | 0.0000 | 0.0000 | 31.9854 | 5.2354 | 22.2249 | -5.3137 | 2.2820 |
| Tb927.3.3750 | 0.0000 | 0.0000 | 0.0000 | 30.1472 | 12.0106 | 17.0655 | -5.3088 | 2.6245 |
| Tb927.7.4240 | 0.0000 | 0.0000 | 0.0000 | 16.5442 | 21.5574 | 21.0343 | -5.3076 | 2.8291 |
| Tb927.9.7670 | 0.0000 | 2.3796 | 7.5211 | 152.5741 | 113.9464 | 151.6055 | -5.2950 | 9.0583 |
| Tb927.3.1340 | 0.0000 | 0.0000 | 0.0000 | 32.7207 | 14.4743 | 11.1124 | -5.2870 | 2.4938 |
| Tb927.11.12950 | 0.0000 | 0.0000 | 0.0000 | 17.2795 | 22.1734 | 18.6530 | -5.2826 | 2.7926 |
| Tb927.6.3480 | 0.0000 | 0.0000 | 0.0000 | 23.8971 | 19.0937 | 14.2874 | -5.2617 | 2.7004 |
| Tb927.4.3630 | 0.0000 | 2.3796 | 0.0000 | 37.8678 | 32.3362 | 40.0842 | -5.2443 | 3.3360 |
| Tb927.8.3790 | 0.0000 | 0.0000 | 2.5070 | 55.1472 | 26.7928 | 28.1780 | -5.2422 | 3.1094 |
| Tb927.7.7080 | 0.0000 | 0.0000 | 0.0000 | 20.2207 | 22.1734 | 13.8906 | -5.2370 | 2.6707 |
| Tb927.11.530 | 3.3218 | 0.0000 | 5.0141 | 110.2945 | 101.0120 | 90.4870 | -5.2267 | 6.8328 |
| Tb927.10.3410 | 0.0000 | 0.0000 | 0.0000 | 19.8530 | 20.0176 | 15.8749 | -5.2227 | 2.6948 |
| Tb927.8.6260 | 0.0000 | 0.0000 | 0.0000 | 21.3236 | 20.0176 | 13.4937 | -5.1991 | 2.6156 |
| Tb927.11.15230 | 0.0000 | 2.3796 | 0.0000 | 44.1178 | 27.4087 | 35.3217 | -5.1985 | 3.1892 |
| Tb927.10.13720 | 0.0000 | 0.0000 | 0.0000 | 17.2795 | 15.7061 | 21.8280 | -5.1973 | 2.6440 |
| Tb927.7.4250 | 0.0000 | 0.0000 | 0.0000 | 14.3383 | 22.7893 | 17.4624 | -5.1928 | 2.6094 |
| Tb927.11.15200 | 0.0000 | 0.0000 | 0.0000 | 23.8971 | 20.6335 | 9.9218 | -5.1893 | 2.4626 |
| Tb927.4.2210 | 0.0000 | 0.0000 | 0.0000 | 25.7354 | 8.3150 | 19.4468 | -5.1616 | 2.3412 |
| Tb927.10.13110 | 0.0000 | 0.0000 | 0.0000 | 22.0589 | 14.7822 | 15.8749 | -5.1414 | 2.5383 |
| Tb927.8.6890 | 0.0000 | 0.0000 | 0.0000 | 29.4119 | 11.7026 | 11.5093 | -5.1388 | 2.3088 |
| Tb927.3.4100 | 0.0000 | 2.3796 | 0.0000 | 32.7207 | 25.8689 | 42.8623 | -5.1233 | 3.0628 |
| Tb927.10.2640 | 0.0000 | 0.0000 | 0.0000 | 13.2353 | 19.7097 | 19.0499 | -5.1220 | 2.5055 |
| Tb927.1.570 | 0.0000 | 0.0000 | 0.0000 | 23.1618 | 15.7061 | 13.0968 | -5.1210 | 2.4640 |
| Tb927.11.12100 | 0.0000 | 0.0000 | 0.0000 | 26.1030 | 9.5469 | 16.2718 | -5.1188 | 2.3284 |
| Tb927.5.3300 | 3.3218 | 0.0000 | 0.0000 | 29.7795 | 37.8795 | 33.3373 | -5.1183 | 3.1289 |
| Tb927.11.13110 | 0.0000 | 0.0000 | 0.0000 | 22.7942 | 17.2459 | 11.5093 | -5.1098 | 2.4224 |

| | | | | | | | | |
|---|---|---|---|---|---|---|---|---|
| Tb927.10.10320 | 0.0000 | 0.0000 | 0.0000 | 13.6030 | 28.3326 | 9.5250 | -5.1088 | 2.2615 |
| Tb927.3.5330 | 0.0000 | 0.0000 | 0.0000 | 22.0589 | 9.5469 | 19.8437 | -5.1053 | 2.3556 |
| Tb927.11.14165 | 0.0000 | 0.0000 | 0.0000 | 20.9560 | 16.6300 | 13.4937 | -5.0964 | 2.4641 |
| Tb927.7.5310 | 0.0000 | 0.0000 | 0.0000 | 28.6766 | 13.8584 | 8.3343 | -5.0903 | 2.1969 |
| Tb927.9.16190 | 0.0000 | 0.0000 | 0.0000 | 14.7059 | 28.3326 | 7.5406 | -5.0839 | 2.1639 |
| Tb927.11.435 | 0.0000 | 0.0000 | 0.0000 | 21.3236 | 3.0796 | 26.1936 | -5.0808 | 1.8889 |
| Tb927.4.1420 | 0.0000 | 0.0000 | 0.0000 | 19.8530 | 21.8654 | 8.7312 | -5.0795 | 2.2885 |
| Tb927.8.2185 | 0.0000 | 0.0000 | 0.0000 | 29.0442 | 13.5504 | 7.5406 | -5.0694 | 2.1303 |
| Tb927.7.7460 | 0.0000 | 2.3796 | 0.0000 | 22.0589 | 37.2636 | 37.7029 | -5.0602 | 2.9396 |
| Tb927.10.3990 | 0.0000 | 2.3796 | 0.0000 | 39.7060 | 25.5610 | 31.7498 | -5.0593 | 2.9867 |
| Tb927.8.1730 | 0.0000 | 0.0000 | 0.0000 | 18.0148 | 22.1734 | 9.5250 | -5.0584 | 2.2952 |
| Tb927.11.11075 | 0.0000 | 0.0000 | 0.0000 | 12.1324 | 14.7822 | 22.6218 | -5.0512 | 2.3489 |
| Tb927.11.16120 | 0.0000 | 0.0000 | 0.0000 | 16.5442 | 13.2424 | 19.4468 | -5.0423 | 2.3966 |
| Tb927.3.1240 | 23.2524 | 11.8982 | 0.0000 | 359.5601 | 343.3791 | 365.9169 | -5.0409 | 23.9775 |
| Tb927.4.360 | 0.0000 | 0.0000 | 0.0000 | 23.1618 | 12.9345 | 12.6999 | -5.0299 | 2.3011 |
| Tb927.11.4680 | 0.0000 | 0.0000 | 0.0000 | 24.2648 | 9.8548 | 14.6843 | -5.0296 | 2.2387 |
| Tb927.3.1260 | 0.0000 | 0.0000 | 0.0000 | 22.4265 | 16.3221 | 9.9218 | -5.0269 | 2.2670 |
| Tb927.5.2040 | 0.0000 | 0.0000 | 0.0000 | 11.7647 | 28.0247 | 8.7312 | -5.0240 | 2.1099 |
| Tb927.4.2000 | 0.0000 | 0.0000 | 0.0000 | 13.2353 | 19.4017 | 15.8749 | -5.0223 | 2.3673 |
| Tb927.4.2370 | 0.0000 | 0.0000 | 0.0000 | 30.8825 | 4.6195 | 12.6999 | -5.0115 | 1.8865 |
| Tb927.6.4860 | 0.0000 | 0.0000 | 0.0000 | 10.6618 | 20.3256 | 17.0655 | -5.0087 | 2.2860 |
| Tb927.8.1080 | 0.0000 | 0.0000 | 0.0000 | 25.7354 | 13.8584 | 8.3343 | -5.0045 | 2.1301 |
| Tb927.10.12760 | 0.0000 | 0.0000 | 0.0000 | 2.5735 | 28.6406 | 16.6687 | -5.0040 | 1.7542 |
| Tb927.6.2670 | 0.0000 | 0.0000 | 0.0000 | 27.2060 | 2.7717 | 17.8593 | -5.0002 | 1.7796 |
| Tb927.11.15320 | 0.0000 | 0.0000 | 0.0000 | 14.7059 | 20.3256 | 12.6999 | -4.9994 | 2.3108 |
| Tb927.9.13240 | 0.0000 | 0.0000 | 0.0000 | 31.9854 | 2.1557 | 13.4937 | -4.9944 | 1.6741 |
| Tb927.8.770 | 0.0000 | 0.0000 | 0.0000 | 16.5442 | 15.0902 | 15.8749 | -4.9915 | 2.3556 |
| Tb927.9.8160 | 9.9653 | 0.0000 | 0.0000 | 92.6474 | 73.9112 | 90.0902 | -4.9603 | 5.8586 |
| Tb927.10.8580 | 0.0000 | 0.0000 | 0.0000 | 22.4265 | 14.4743 | 9.1281 | -4.9463 | 2.1314 |
| Tb927.3.2400 | 0.0000 | 2.3796 | 2.5070 | 53.3090 | 50.5060 | 59.9278 | -4.9439 | 4.0054 |
| Tb927.11.3150 | 0.0000 | 0.0000 | 0.0000 | 13.9706 | 12.6265 | 19.0499 | -4.9331 | 2.2310 |
| Tb927.11.6210 | 0.0000 | 0.0000 | 0.0000 | 6.9853 | 10.7787 | 27.7811 | -4.9294 | 1.9320 |
| Tb927.4.4660 | 0.0000 | 0.0000 | 0.0000 | 13.6030 | 17.8619 | 13.8906 | -4.9253 | 2.2387 |
| Tb927.8.4690 | 0.0000 | 0.0000 | 0.0000 | 22.4265 | 4.3115 | 18.6530 | -4.9243 | 1.8629 |
| Tb927.11.16130 | 3.3218 | 2.3796 | 0.0000 | 61.7649 | 44.9626 | 56.7528 | -4.9233 | 3.9553 |
| Tb927.9.10550 | 0.0000 | 0.0000 | 0.0000 | 17.2795 | 12.0106 | 15.8749 | -4.9180 | 2.2200 |
| Tb927.11.2440 | 0.0000 | 0.0000 | 0.0000 | 16.1765 | 13.5504 | 15.0812 | -4.9069 | 2.2279 |
| Tb927.11.5840 | 0.0000 | 0.0000 | 0.0000 | 18.7501 | 10.7787 | 15.0812 | -4.9000 | 2.1608 |
| Tb927.10.6610 | 0.0000 | 0.0000 | 0.0000 | 22.0589 | 12.9345 | 9.5250 | -4.8979 | 2.0795 |

| | | | | | | | | |
|---|---|---|---|---|---|---|---|---|
| Tb927.9.8570 | 0.0000 | 0.0000 | 0.0000 | 12.5000 | 2.7717 | 28.9717 | -4.8869 | 1.6561 |
| Tb927.10.13310 | 0.0000 | 0.0000 | 0.0000 | 15.0736 | 12.0106 | 17.0655 | -4.8851 | 2.1782 |
| Tb927.11.7702 | 0.0000 | 0.0000 | 0.0000 | 22.0589 | 12.3185 | 9.5250 | -4.8777 | 2.0486 |
| Tb927.6.4910 | 0.0000 | 0.0000 | 0.0000 | 11.3971 | 16.0141 | 16.2718 | -4.8706 | 2.1488 |
| Tb927.11.10620 | 0.0000 | 0.0000 | 0.0000 | 18.3824 | 14.4743 | 10.7156 | -4.8672 | 2.1187 |
| Tb927.4.4700 | 0.0000 | 0.0000 | 2.5070 | 16.9118 | 22.4813 | 45.2435 | -4.8618 | 2.4908 |
| Tb927.10.9440 | 0.0000 | 0.0000 | 0.0000 | 17.6471 | 19.7097 | 5.9531 | -4.8595 | 1.9191 |
| Tb927.8.6360 | 0.0000 | 0.0000 | 0.0000 | 22.0589 | 9.2389 | 11.9062 | -4.8539 | 2.0060 |
| Tb927.7.5600 | 0.0000 | 0.0000 | 0.0000 | 20.5883 | 5.5433 | 17.0655 | -4.8529 | 1.8856 |
| Tb927.11.12150 | 0.0000 | 0.0000 | 0.0000 | 9.5589 | 21.8654 | 11.5093 | -4.8470 | 2.0020 |
| Tb927.1.2700 | 6.6435 | 2.3796 | 0.0000 | 65.4414 | 82.2262 | 85.7246 | -4.8431 | 5.5979 |
| Tb927.5.3710 | 0.0000 | 0.0000 | 0.0000 | 12.1324 | 21.8654 | 8.7312 | -4.8404 | 1.9815 |
| Tb927.10.4520 | 0.0000 | 0.0000 | 0.0000 | 14.7059 | 11.7026 | 16.2718 | -4.8363 | 2.1129 |
| Tb927.9.10790 | 0.0000 | 7.1389 | 0.0000 | 80.5150 | 72.3714 | 73.0246 | -4.8307 | 5.4231 |
| Tb927.6.3970 | 0.0000 | 0.0000 | 0.0000 | 15.8089 | 15.0902 | 11.5093 | -4.8282 | 2.1006 |
| Tb927.11.6780 | 0.0000 | 0.0000 | 0.0000 | 15.8089 | 18.1698 | 8.3343 | -4.8257 | 2.0017 |
| Tb927.11.7850 | 0.0000 | 0.0000 | 0.0000 | 19.8530 | 18.7858 | 3.5719 | -4.8223 | 1.7246 |
| Tb927.10.6490 | 0.0000 | 0.0000 | 0.0000 | 13.2353 | 9.5469 | 19.4468 | -4.8203 | 2.0180 |
| Tb927.8.1030 | 0.0000 | 0.0000 | 0.0000 | 13.9706 | 16.9380 | 11.1124 | -4.8154 | 2.0708 |
| Tb927.11.5830 | 0.0000 | 0.0000 | 0.0000 | 15.8089 | 12.3185 | 13.8906 | -4.8141 | 2.0922 |
| Tb927.10.1440 | 0.0000 | 0.0000 | 0.0000 | 13.2353 | 14.4743 | 14.2874 | -4.8138 | 2.1021 |
| Tb927.7.3140 | 0.0000 | 2.3796 | 0.0000 | 25.7354 | 25.8689 | 30.1623 | -4.8128 | 2.6736 |
| Tb927.6.3450 | 0.0000 | 0.0000 | 0.0000 | 10.6618 | 20.9415 | 10.3187 | -4.8127 | 1.9790 |
| Tb927.11.3420 | 0.0000 | 0.0000 | 0.0000 | 25.3677 | 9.8548 | 6.7468 | -4.8127 | 1.8120 |
| Tb927.10.2190 | 0.0000 | 0.0000 | 0.0000 | 9.9265 | 8.6230 | 23.4155 | -4.8110 | 1.8947 |
| Tb927.9.9060 | 0.0000 | 0.0000 | 5.0141 | 43.7501 | 43.7308 | 61.5153 | -4.8059 | 3.5975 |
| Tb927.8.8235 | 0.0000 | 0.0000 | 0.0000 | 19.1177 | 9.5469 | 13.0968 | -4.8048 | 2.0017 |
| Tb927.7.4190 | 0.0000 | 2.3796 | 0.0000 | 26.1030 | 34.7999 | 20.2405 | -4.8033 | 2.5883 |
| Tb927.10.4320 | 0.0000 | 0.0000 | 0.0000 | 16.9118 | 14.7822 | 9.9218 | -4.8011 | 2.0297 |
| Tb927.9.11380 | 0.0000 | 2.3796 | 0.0000 | 36.7648 | 16.3221 | 27.7811 | -4.7961 | 2.4909 |
| Tb927.9.15870 | 0.0000 | 0.0000 | 2.5070 | 40.8090 | 16.9380 | 23.0186 | -4.7946 | 2.4535 |
| Tb927.8.3840 | 0.0000 | 0.0000 | 0.0000 | 17.2795 | 7.6991 | 16.2718 | -4.7865 | 1.9410 |
| Tb927.6.3300 | 0.0000 | 0.0000 | 0.0000 | 25.7354 | 7.0832 | 8.3343 | -4.7838 | 1.7614 |
| Tb927.10.5060 | 0.0000 | 0.0000 | 0.0000 | 14.3383 | 16.0141 | 10.7156 | -4.7822 | 2.0279 |
| Tb927.11.11860 | 9.9653 | 11.8982 | 0.0000 | 195.2213 | 193.7090 | 200.0240 | -4.7782 | 14.2944 |
| Tb927.8.7560 | 0.0000 | 0.0000 | 2.5070 | 22.4265 | 39.4193 | 17.8593 | -4.7780 | 2.4574 |
| Tb927.11.9970 | 0.0000 | 0.0000 | 0.0000 | 10.2942 | 13.5504 | 17.0655 | -4.7755 | 2.0030 |
| Tb927.11.1280 | 0.0000 | 2.3796 | 0.0000 | 34.1913 | 20.3256 | 24.6061 | -4.7651 | 2.5385 |
| Tb927.10.16170 | 0.0000 | 4.7593 | 0.0000 | 47.7943 | 33.2600 | 62.3091 | -4.7624 | 3.3816 |

| | | | | | | | | |
|---|---|---|---|---|---|---|---|---|
| Tb927.11.4450 | 0.0000 | 0.0000 | 0.0000 | 15.4412 | 12.6265 | 12.3031 | -4.7567 | 2.0130 |
| Tb927.9.8580 | 0.0000 | 0.0000 | 0.0000 | 5.5147 | 21.5574 | 13.0968 | -4.7508 | 1.7659 |
| Tb927.10.12210 | 0.0000 | 0.0000 | 0.0000 | 10.2942 | 14.7822 | 15.0812 | -4.7492 | 1.9839 |
| Tb927.4.4180 | 0.0000 | 0.0000 | 0.0000 | 22.0589 | 14.7822 | 2.7781 | -4.7305 | 1.5757 |
| Tb927.9.9960 | 3.3218 | 0.0000 | 0.0000 | 31.6178 | 25.8689 | 19.4468 | -4.7256 | 2.4998 |
| Tb927.10.10290 | 0.0000 | 0.0000 | 0.0000 | 13.6030 | 16.3221 | 9.5250 | -4.7245 | 1.9315 |
| Tb927.10.11060 | 0.0000 | 0.0000 | 0.0000 | 8.0883 | 8.0070 | 23.4155 | -4.7240 | 1.7499 |
| Tb927.11.16690 | 0.0000 | 0.0000 | 0.0000 | 15.4412 | 12.0106 | 11.9062 | -4.7200 | 1.9613 |
| Tb927.1.1130 | 0.0000 | 0.0000 | 0.0000 | 9.1912 | 20.9415 | 9.1281 | -4.7183 | 1.8194 |
| Tb927.6.1270 | 0.0000 | 0.0000 | 0.0000 | 19.4854 | 4.6195 | 15.0812 | -4.7123 | 1.7040 |
| Tb927.11.3320 | 0.0000 | 0.0000 | 0.0000 | 24.2648 | 9.2389 | 5.5562 | -4.7091 | 1.6699 |
| Tb927.4.1830 | 0.0000 | 0.0000 | 0.0000 | 13.6030 | 19.4017 | 5.9531 | -4.7070 | 1.7635 |
| Tb927.9.8060 | 0.0000 | 0.0000 | 0.0000 | 14.7059 | 16.9380 | 7.1437 | -4.7003 | 1.8268 |
| Tb927.11.2250 | 0.0000 | 0.0000 | 0.0000 | 18.3824 | 13.2424 | 7.1437 | -4.6989 | 1.8132 |
| Tb927.6.4950 | 0.0000 | 0.0000 | 0.0000 | 22.7942 | 8.3150 | 7.5406 | -4.6935 | 1.7205 |
| Tb927.6.4150 | 0.0000 | 0.0000 | 5.0141 | 44.4854 | 47.1184 | 46.0373 | -4.6918 | 3.4796 |
| Tb927.3.1400 | 0.0000 | 0.0000 | 0.0000 | 8.4559 | 12.0106 | 17.8593 | -4.6811 | 1.8363 |
| Tb927.3.5280 | 0.0000 | 0.0000 | 0.0000 | 9.1912 | 20.6335 | 8.3343 | -4.6773 | 1.7624 |
| Tb927.11.3990 | 3.3218 | 0.0000 | 0.0000 | 36.3972 | 20.9415 | 16.6687 | -4.6693 | 2.3292 |
| Tb927.4.4160 | 3.3218 | 0.0000 | 0.0000 | 41.5443 | 11.7026 | 20.6374 | -4.6659 | 2.1686 |
| Tb927.3.2477 | 0.0000 | 0.0000 | 0.0000 | 12.1324 | 16.9380 | 8.7312 | -4.6632 | 1.8310 |
| Tb927.7.5450 | 0.0000 | 0.0000 | 0.0000 | 13.2353 | 11.0867 | 13.4937 | -4.6620 | 1.8934 |
| Tb927.3.945 | 0.0000 | 0.0000 | 0.0000 | 10.2942 | 16.3221 | 11.1124 | -4.6600 | 1.8542 |
| Tb927.10.6390 | 0.0000 | 2.3796 | 0.0000 | 24.2648 | 20.3256 | 28.9717 | -4.6598 | 2.4348 |
| Tb927.3.1330 | 0.0000 | 0.0000 | 0.0000 | 15.8089 | 12.0106 | 9.9218 | -4.6597 | 1.8599 |
| Tb927.11.13730 | 0.0000 | 0.0000 | 0.0000 | 14.3383 | 14.1663 | 9.1281 | -4.6561 | 1.8505 |
| Tb927.10.5120 | 0.0000 | 0.0000 | 0.0000 | 8.0883 | 9.8548 | 19.4468 | -4.6449 | 1.7505 |
| Tb927.11.15440 | 0.0000 | 0.0000 | 0.0000 | 15.8089 | 12.0106 | 9.5250 | -4.6445 | 1.8363 |
| Tb927.7.4380 | 0.0000 | 0.0000 | 0.0000 | 13.6030 | 11.3946 | 12.3031 | -4.6424 | 1.8701 |
| Tb927.8.5780 | 0.0000 | 0.0000 | 0.0000 | 6.2500 | 12.0106 | 19.0499 | -4.6423 | 1.7137 |
| Tb927.6.3250 | 0.0000 | 0.0000 | 0.0000 | 13.6030 | 18.4778 | 5.1593 | -4.6420 | 1.6724 |
| Tb927.7.6490 | 0.0000 | 2.3796 | 0.0000 | 26.8383 | 18.7858 | 26.9874 | -4.6409 | 2.3981 |
| Tb927.3.1540 | 0.0000 | 0.0000 | 0.0000 | 15.0736 | 4.6195 | 17.4624 | -4.6352 | 1.6462 |
| Tb927.10.12010 | 0.0000 | 0.0000 | 0.0000 | 25.3677 | 1.8478 | 9.9218 | -4.6352 | 1.3776 |
| Tb927.9.3560 | 0.0000 | 0.0000 | 5.0141 | 50.3678 | 44.3467 | 36.9092 | -4.6284 | 3.3035 |
| Tb927.3.2210 | 0.0000 | 0.0000 | 0.0000 | 11.3971 | 5.2354 | 20.2405 | -4.6241 | 1.6406 |
| Tb927.9.3490 | 0.0000 | 0.0000 | 0.0000 | 22.0589 | 12.3185 | 2.3812 | -4.6222 | 1.4488 |
| Tb927.10.13590 | 0.0000 | 0.0000 | 0.0000 | 25.0001 | 4.9274 | 6.7468 | -4.6175 | 1.5144 |
| Tb927.6.830 | 0.0000 | 0.0000 | 0.0000 | 12.1324 | 14.7822 | 9.5250 | -4.6098 | 1.8043 |

| | | | | | | | | |
|---|---|---|---|---|---|---|---|---|
| Tb927.4.3780 | 0.0000 | 0.0000 | 0.0000 | 20.2207 | 6.7752 | 9.1281 | -4.5956 | 1.6481 |
| Tb927.9.11050 | 0.0000 | 0.0000 | 0.0000 | 7.7206 | 17.8619 | 10.3187 | -4.5888 | 1.7056 |
| Tb927.3.870 | 6.6435 | 35.6947 | 0.0000 | 329.4129 | 340.9154 | 361.5513 | -4.5872 | 3.3456 |
| Tb927.10.12350 | 3.3218 | 0.0000 | 2.5070 | 63.9708 | 22.4813 | 44.0529 | -4.5849 | 2.9930 |
| Tb927.10.14210 | 0.0000 | 0.0000 | 0.0000 | 15.0736 | 8.3150 | 12.3031 | -4.5782 | 1.7454 |
| Tb927.11.730 | 0.0000 | 0.0000 | 0.0000 | 12.8677 | 9.2389 | 13.4937 | -4.5745 | 1.7669 |
| Tb927.9.7710 | 0.0000 | 0.0000 | 0.0000 | 12.1324 | 16.3221 | 6.7468 | -4.5605 | 1.6729 |
| Tb927.10.6190 | 0.0000 | 0.0000 | 0.0000 | 10.6618 | 9.8548 | 14.6843 | -4.5582 | 1.7461 |
| Tb927.6.4930 | 0.0000 | 0.0000 | 0.0000 | 10.2942 | 17.2459 | 7.5406 | -4.5557 | 1.6729 |
| Tb927.7.3430 | 0.0000 | 0.0000 | 0.0000 | 3.3088 | 12.9345 | 18.6530 | -4.5461 | 1.4802 |
| Tb927.9.12140 | 0.0000 | 0.0000 | 12.5352 | 84.5591 | 121.6455 | 102.7901 | -4.5429 | 6.8140 |
| Tb927.7.4530 | 0.0000 | 0.0000 | 0.0000 | 12.5000 | 14.1663 | 7.9375 | -4.5354 | 1.6962 |
| Tb927.10.2070 | 0.0000 | 0.0000 | 0.0000 | 14.7059 | 4.3115 | 15.4780 | -4.5281 | 1.5445 |
| Tb927.4.5440 | 0.0000 | 0.0000 | 0.0000 | 5.8824 | 15.3982 | 13.0968 | -4.5255 | 1.6155 |
| Tb927.1.4500 | 0.0000 | 2.3796 | 2.5070 | 38.6031 | 52.3538 | 30.9561 | -4.5247 | 3.1023 |
| Tb927.6.1870 | 9.9653 | 14.2779 | 0.0000 | 165.0741 | 224.1973 | 164.7023 | -4.5226 | 12.3788 |
| Tb927.5.4340 | 0.0000 | 0.0000 | 0.0000 | 20.5883 | 7.6991 | 5.9531 | -4.5189 | 1.5266 |
| Tb927.11.11135 | 19.9306 | 0.0000 | 0.0000 | 155.5152 | 113.3305 | 167.0835 | -4.5184 | 1.8119 |
| Tb927.11.3090 | 0.0000 | 0.0000 | 0.0000 | 6.9853 | 10.7787 | 16.2718 | -4.5098 | 1.6283 |
| Tb927.7.5480 | 0.0000 | 0.0000 | 0.0000 | 18.7501 | 3.3876 | 11.9062 | -4.5094 | 1.4521 |
| Tb927.11.13980 | 0.0000 | 0.0000 | 0.0000 | 18.7501 | 12.6265 | 2.3812 | -4.4995 | 1.3714 |
| Tb927.7.6550 | 0.0000 | 0.0000 | 0.0000 | 8.8236 | 12.6265 | 12.3031 | -4.4987 | 1.6811 |
| Tb927.11.2080 | 0.0000 | 0.0000 | 0.0000 | 8.8236 | 4.6195 | 20.2405 | -4.4934 | 1.4735 |
| Tb927.8.7390 | 29.8959 | 0.0000 | 5.0141 | 248.1626 | 256.8414 | 248.4425 | -4.4895 | 3.2866 |
| Tb927.8.3600 | 0.0000 | 0.0000 | 2.5070 | 36.7648 | 11.3946 | 17.0655 | -4.4862 | 1.9826 |
| Tb927.6.4020 | 0.0000 | 0.0000 | 0.0000 | 7.3530 | 12.9345 | 13.0968 | -4.4828 | 1.6330 |
| Tb927.4.970 | 0.0000 | 0.0000 | 0.0000 | 12.1324 | 13.2424 | 7.9375 | -4.4804 | 1.6460 |
| Tb927.11.9870 | 0.0000 | 0.0000 | 0.0000 | 11.3971 | 16.3221 | 5.5562 | -4.4796 | 1.5530 |
| Tb927.8.2190 | 0.0000 | 0.0000 | 0.0000 | 11.3971 | 6.7752 | 15.0812 | -4.4755 | 1.5995 |
| Tb927.11.13910 | 0.0000 | 0.0000 | 0.0000 | 13.9706 | 0.9239 | 18.2562 | -4.4707 | 1.1929 |
| Tb927.10.6630 | 0.0000 | 16.6575 | 2.5070 | 173.1624 | 128.7287 | 163.1148 | -4.4693 | 10.2034 |
| Tb927.6.3680 | 0.0000 | 0.0000 | 0.0000 | 10.6618 | 15.7061 | 6.3500 | -4.4551 | 1.5591 |
| Tb927.11.13710 | 0.0000 | 0.0000 | 0.0000 | 12.1324 | 11.0867 | 9.5250 | -4.4549 | 1.6473 |
| Tb927.7.6200 | 3.3218 | 0.0000 | 0.0000 | 21.3236 | 19.7097 | 22.6218 | -4.4515 | 2.1977 |
| Tb927.3.4120 | 0.0000 | 0.0000 | 0.0000 | 6.6177 | 15.0902 | 10.7156 | -4.4415 | 1.5596 |
| Tb927.11.7900 | 0.0000 | 2.3796 | 0.0000 | 23.5295 | 26.4848 | 13.0968 | -4.4408 | 2.0736 |
| Tb927.11.5460 | 0.0000 | 0.0000 | 0.0000 | 17.6471 | 12.6265 | 1.9844 | -4.4341 | 1.2940 |
| Tb927.11.8910 | 0.0000 | 0.0000 | 10.0282 | 72.0591 | 86.5377 | 70.6434 | -4.4322 | 5.4608 |
| Tb927.10.8890 | 0.0000 | 0.0000 | 5.0141 | 42.6472 | 52.0458 | 19.4468 | -4.4291 | 2.6356 |

| | | | | | | | | |
|---|---|---|---|---|---|---|---|---|
| Tb927.10.7820 | 0.0000 | 0.0000 | 0.0000 | 14.7059 | 13.8584 | 3.5719 | -4.4289 | 1.4180 |
| Tb927.7.610 | 3.3218 | 30.9354 | 0.0000 | 262.5009 | 218.3460 | 267.8893 | -4.4250 | 2.5151 |
| Tb927.11.1000 | 0.0000 | 0.0000 | 0.0000 | 14.7059 | 5.8513 | 11.5093 | -4.4233 | 1.5250 |
| Tb927.10.6580 | 0.0000 | 0.0000 | 0.0000 | 14.3383 | 6.1593 | 11.5093 | -4.4206 | 1.5360 |
| Tb927.11.180 | 0.0000 | 0.0000 | 0.0000 | 13.2353 | 8.3150 | 10.3187 | -4.4150 | 1.5822 |
| Tb927.11.6710 | 0.0000 | 0.0000 | 0.0000 | 21.6913 | 0.6159 | 9.5250 | -4.4127 | 1.0870 |
| Tb927.5.1040 | 0.0000 | 0.0000 | 0.0000 | 14.7059 | 9.5469 | 7.5406 | -4.4123 | 1.5526 |
| Tb927.7.3660 | 0.0000 | 0.0000 | 0.0000 | 11.7647 | 4.9274 | 15.0812 | -4.4095 | 1.4733 |
| Tb927.10.15220 | 3.3218 | 0.0000 | 0.0000 | 25.0001 | 21.2495 | 15.4780 | -4.4080 | 2.0969 |
| Tb927.7.4925 | 0.0000 | 0.0000 | 0.0000 | 10.2942 | 18.1698 | 3.1750 | -4.4072 | 1.3523 |
| Tb927.11.13600 | 0.0000 | 0.0000 | 0.0000 | 13.6030 | 4.6195 | 13.4937 | -4.4070 | 1.4614 |
| Tb927.4.1360 | 0.0000 | 2.3796 | 0.0000 | 19.4854 | 17.5539 | 24.6061 | -4.4048 | 2.1091 |
| Tb927.8.7770 | 0.0000 | 0.0000 | 0.0000 | 12.5000 | 10.4708 | 8.3343 | -4.3901 | 1.5630 |
| Tb927.9.15820 | 0.0000 | 0.0000 | 0.0000 | 11.3971 | 15.0902 | 4.7625 | -4.3889 | 1.4450 |
| Tb927.10.13930 | 0.0000 | 0.0000 | 2.5070 | 18.7501 | 16.3221 | 25.7967 | -4.3863 | 2.0673 |
| Tb927.6.4530 | 0.0000 | 2.3796 | 0.0000 | 20.2207 | 30.1804 | 10.3187 | -4.3856 | 1.9191 |
| Tb927.7.3620 | 3.3218 | 0.0000 | 0.0000 | 31.6178 | 14.7822 | 14.2874 | -4.3827 | 1.9588 |
| Tb927.10.8710 | 0.0000 | 0.0000 | 0.0000 | 16.5442 | 3.0796 | 11.5093 | -4.3803 | 1.3410 |
| Tb927.4.3820 | 0.0000 | 0.0000 | 0.0000 | 9.9265 | 12.3185 | 8.7312 | -4.3753 | 1.5530 |
| Tb927.7.7010 | 0.0000 | 0.0000 | 0.0000 | 11.3971 | 12.6265 | 6.7468 | -4.3660 | 1.5086 |
| Tb927.11.7690 | 0.0000 | 0.0000 | 0.0000 | 13.9706 | 3.6956 | 13.0968 | -4.3629 | 1.3755 |
| Tb927.11.5990 | 0.0000 | 0.0000 | 0.0000 | 11.3971 | 10.1628 | 9.1281 | -4.3612 | 1.5478 |
| Tb927.9.14300 | 6.6435 | 0.0000 | 2.5070 | 66.5443 | 48.9662 | 51.5935 | -4.3513 | 4.2454 |
| Tb927.6.3650 | 0.0000 | 0.0000 | 2.5070 | 31.6178 | 7.0832 | 20.6374 | -4.3492 | 1.7676 |
| Tb927.11.4105 | 0.0000 | 2.3796 | 0.0000 | 26.8383 | 12.9345 | 19.0499 | -4.3370 | 1.9547 |
| Tb927.5.3760 | 0.0000 | 0.0000 | 0.0000 | 12.8677 | 9.5469 | 7.5406 | -4.3264 | 1.4808 |
| Tb927.7.2590 | 0.0000 | 0.0000 | 0.0000 | 10.2942 | 10.4708 | 9.1281 | -4.3235 | 1.5100 |
| Tb927.7.5790 | 0.0000 | 0.0000 | 0.0000 | 2.2059 | 14.1663 | 13.4937 | -4.3224 | 1.2424 |
| Tb927.11.12300 | 0.0000 | 0.0000 | 0.0000 | 9.9265 | 6.4672 | 13.4937 | -4.3216 | 1.4521 |
| Tb927.4.5090 | 0.0000 | 0.0000 | 0.0000 | 12.8677 | 8.6230 | 8.3343 | -4.3198 | 1.4795 |
| Tb927.1.1210 | 0.0000 | 0.0000 | 0.0000 | 7.3530 | 10.1628 | 12.3031 | -4.3194 | 1.4768 |
| Tb927.11.8900 | 0.0000 | 0.0000 | 0.0000 | 7.7206 | 17.5539 | 4.3656 | -4.3133 | 1.3238 |
| Tb927.6.3750 | 0.0000 | 0.0000 | 0.0000 | 12.8677 | 6.4672 | 10.3187 | -4.3107 | 1.4464 |
| Tb927.9.7250 | 0.0000 | 0.0000 | 0.0000 | 6.9853 | 9.5469 | 13.0968 | -4.3099 | 1.4536 |
| Tb927.10.11910 | 0.0000 | 0.0000 | 0.0000 | 22.7942 | 2.7717 | 3.9687 | -4.3051 | 1.1385 |
| Tb927.8.6400 | 3.3218 | 0.0000 | 0.0000 | 15.0736 | 25.5610 | 16.6687 | -4.3015 | 1.9539 |
| Tb927.9.2800 | 0.0000 | 4.7593 | 0.0000 | 41.5443 | 39.4193 | 21.8280 | -4.2902 | 2.5581 |
| Tb927.11.620 | 0.0000 | 0.0000 | 0.0000 | 12.1324 | 4.0035 | 13.0968 | -4.2892 | 1.3375 |
| Tb927.11.7940 | 0.0000 | 0.0000 | 0.0000 | 13.9706 | 12.0106 | 3.1750 | -4.2884 | 1.2881 |

| | | | | | | | | |
|---|---|---|---|---|---|---|---|---|
| Tb927.8.1100 | 0.0000 | 0.0000 | 0.0000 | 8.4559 | 15.3982 | 5.1593 | -4.2821 | 1.3515 |
| Tb927.11.5120 | 0.0000 | 0.0000 | 0.0000 | 6.6177 | 18.7858 | 3.5719 | -4.2808 | 1.2380 |
| Tb927.3.1160 | 0.0000 | 0.0000 | 0.0000 | 12.5000 | 7.6991 | 8.7312 | -4.2756 | 1.4320 |
| Tb927.7.3580 | 0.0000 | 0.0000 | 0.0000 | 13.2353 | 8.9309 | 6.7468 | -4.2753 | 1.4123 |
| Tb927.4.460 | 0.0000 | 19.0372 | 0.0000 | 112.1327 | 157.6772 | 130.1743 | -4.2720 | 7.2581 |
| Tb927.10.11700 | 0.0000 | 0.0000 | 0.0000 | 15.4412 | 3.0796 | 10.3187 | -4.2699 | 1.2600 |
| Tb927.11.5290 | 0.0000 | 0.0000 | 0.0000 | 8.0883 | 13.8584 | 6.7468 | -4.2657 | 1.3883 |
| Tb927.11.8850 | 0.0000 | 0.0000 | 0.0000 | 2.9412 | 21.2495 | 4.3656 | -4.2599 | 1.1357 |
| Tb927.7.2400 | 0.0000 | 0.0000 | 0.0000 | 15.0736 | 1.2319 | 12.3031 | -4.2582 | 1.1070 |
| Tb927.10.11350 | 0.0000 | 0.0000 | 0.0000 | 17.2795 | 7.6991 | 3.5719 | -4.2572 | 1.2480 |
| Tb927.10.10000 | 0.0000 | 0.0000 | 0.0000 | 4.0441 | 14.1663 | 10.3187 | -4.2569 | 1.3075 |
| Tb927.8.5990 | 0.0000 | 0.0000 | 0.0000 | 3.3088 | 20.0176 | 5.1593 | -4.2562 | 1.1748 |
| Tb927.11.7050 | 0.0000 | 0.0000 | 0.0000 | 5.1471 | 15.3982 | 7.9375 | -4.2552 | 1.3252 |
| Tb927.5.3640 | 0.0000 | 0.0000 | 0.0000 | 13.6030 | 8.9309 | 5.9531 | -4.2540 | 1.3700 |
| Tb927.10.3160 | 0.0000 | 0.0000 | 0.0000 | 11.7647 | 12.3185 | 4.3656 | -4.2531 | 1.3270 |
| Tb927.3.1970 | 0.0000 | 0.0000 | 0.0000 | 16.5442 | 1.2319 | 10.7156 | -4.2524 | 1.0979 |
| Tb927.9.2160 | 0.0000 | 0.0000 | 0.0000 | 11.3971 | 0.6159 | 16.2718 | -4.2416 | 1.0085 |
| Tb927.11.12820 | 0.0000 | 0.0000 | 5.0141 | 33.8236 | 31.4123 | 34.5280 | -4.2298 | 2.6511 |
| Tb927.11.13780 | 0.0000 | 0.0000 | 0.0000 | 13.9706 | 10.7787 | 3.1750 | -4.2260 | 1.2392 |
| Tb927.9.13680 | 0.0000 | 0.0000 | 0.0000 | 4.7794 | 14.7822 | 8.3343 | -4.2250 | 1.2961 |
| Tb927.11.3100 | 0.0000 | 2.3796 | 15.0422 | 91.5444 | 124.1092 | 130.1743 | -4.2249 | 7.6507 |
| Tb927.8.5680 | 0.0000 | 0.0000 | 0.0000 | 10.6618 | 9.2389 | 7.9375 | -4.2207 | 1.3939 |
| Tb927.4.1930 | 0.0000 | 0.0000 | 0.0000 | 16.1765 | 9.2389 | 2.3812 | -4.2190 | 1.1716 |
| Tb927.10.4730 | 0.0000 | 14.2779 | 0.0000 | 115.8092 | 95.1607 | 79.3746 | -4.2154 | 6.0592 |
| Tb927.10.2700 | 0.0000 | 0.0000 | 0.0000 | 11.0294 | 1.2319 | 15.4780 | -4.2133 | 1.0794 |
| Tb927.9.14190 | 0.0000 | 0.0000 | 0.0000 | 17.6471 | 3.6956 | 6.3500 | -4.2120 | 1.2000 |
| Tb927.4.5040 | 0.0000 | 0.0000 | 2.5070 | 14.3383 | 29.8724 | 9.5250 | -4.2097 | 1.7057 |
| Tb927.3.5080 | 0.0000 | 11.8982 | 0.0000 | 77.2061 | 62.5166 | 101.2026 | -4.2065 | 5.1841 |
| Tb927.11.12850 | 0.0000 | 0.0000 | 0.0000 | 5.5147 | 16.0141 | 5.9531 | -4.2040 | 1.2571 |
| Tb927.8.560 | 0.0000 | 0.0000 | 0.0000 | 7.7206 | 11.3946 | 8.3343 | -4.2010 | 1.3641 |
| Tb927.5.650 | 0.0000 | 0.0000 | 0.0000 | 8.4559 | 17.2459 | 1.5875 | -4.1941 | 1.0857 |
| Tb927.9.11070 | 0.0000 | 0.0000 | 0.0000 | 9.1912 | 6.4672 | 11.5093 | -4.1842 | 1.3366 |
| Tb927.3.2410 | 0.0000 | 4.7593 | 0.0000 | 25.0001 | 25.2530 | 45.2435 | -4.1835 | 2.3924 |
| Tb927.10.260 | 0.0000 | 0.0000 | 0.0000 | 14.7059 | 6.4672 | 5.9531 | -4.1828 | 1.2736 |
| Tb927.9.8550 | 0.0000 | 0.0000 | 0.0000 | 9.9265 | 10.7787 | 6.3500 | -4.1802 | 1.3338 |
| Tb927.8.2300 | 0.0000 | 2.3796 | 0.0000 | 15.4412 | 24.3291 | 12.6999 | -4.1747 | 1.7820 |
| Tb927.5.2750 | 0.0000 | 0.0000 | 0.0000 | 15.4412 | 4.3115 | 7.1437 | -4.1699 | 1.2199 |
| Tb927.3.3150 | 0.0000 | 0.0000 | 0.0000 | 11.3971 | 11.0867 | 4.3656 | -4.1695 | 1.2619 |
| Tb927.10.13260 | 0.0000 | 0.0000 | 0.0000 | 16.9118 | 4.0035 | 5.9531 | -4.1685 | 1.1797 |

| | | | | | | | | |
|---|---|---|---|---|---|---|---|---|
| Tb927.3.2475 | 9.9653 | 0.0000 | 0.0000 | 38.6031 | 44.9626 | 67.8653 | -4.1662 | 3.4310 |
| Tb927.9.2260 | 26.5742 | 30.9354 | 0.0000 | 406.6190 | 275.9352 | 340.1202 | -4.1594 | 3.5098 |
| Tb927.11.2270 | 0.0000 | 0.0000 | 7.5211 | 40.4413 | 46.5025 | 55.1653 | -4.1578 | 3.5461 |
| Tb927.10.5550 | 0.0000 | 0.0000 | 0.0000 | 6.9853 | 4.6195 | 15.0812 | -4.1576 | 1.2227 |
| Tb927.8.4310 | 0.0000 | 0.0000 | 0.0000 | 14.3383 | 5.5433 | 6.7468 | -4.1557 | 1.2494 |
| Tb927.2.3080 | 3.3218 | 0.0000 | 0.0000 | 23.8971 | 11.7026 | 16.2718 | -4.1557 | 1.7635 |
| Tb927.8.2530 | 0.0000 | 0.0000 | 0.0000 | 10.6618 | 8.3150 | 7.5406 | -4.1504 | 1.3228 |
| Tb927.7.6660 | 3.3218 | 0.0000 | 2.5070 | 32.7207 | 34.7999 | 28.1780 | -4.1428 | 2.6196 |
| Tb927.10.2600 | 0.0000 | 0.0000 | 0.0000 | 14.3383 | 6.4672 | 5.5562 | -4.1417 | 1.2340 |
| Tb927.4.2850 | 0.0000 | 0.0000 | 0.0000 | 13.2353 | 6.7752 | 6.3500 | -4.1416 | 1.2642 |
| Tb927.10.15580 | 0.0000 | 0.0000 | 0.0000 | 6.6177 | 5.8513 | 13.8906 | -4.1402 | 1.2464 |
| Tb927.11.16270 | 0.0000 | 0.0000 | 2.5070 | 14.3383 | 20.0176 | 16.6687 | -4.1335 | 1.7948 |
| Tb927.10.1820 | 0.0000 | 2.3796 | 0.0000 | 18.7501 | 14.7822 | 17.4624 | -4.1315 | 1.8017 |
| Tb927.9.9870 | 0.0000 | 45.2133 | 7.5211 | 324.6335 | 288.2537 | 327.4202 | -4.1310 | 2.6332 |
| Tb927.7.3380 | 3.3218 | 21.4168 | 0.0000 | 159.5594 | 149.6702 | 150.0180 | -4.1302 | 9.2813 |
| Tb927.11.15100 | 0.0000 | 0.0000 | 0.0000 | 16.5442 | 4.3115 | 5.1593 | -4.1221 | 1.1446 |
| Tb927.10.1290 | 0.0000 | 0.0000 | 0.0000 | 11.7647 | 9.8548 | 4.3656 | -4.1221 | 1.2238 |
| Tb927.7.6170 | 0.0000 | 0.0000 | 0.0000 | 16.9118 | 4.3115 | 4.7625 | -4.1205 | 1.1325 |
| Tb927.11.6690 | 0.0000 | 0.0000 | 2.5070 | 16.5442 | 19.7097 | 14.2874 | -4.1199 | 1.7804 |
| Tb927.10.13800 | 0.0000 | 0.0000 | 0.0000 | 11.3971 | 4.6195 | 9.9218 | -4.1171 | 1.2318 |
| Tb927.7.2090 | 26.5742 | 9.5186 | 0.0000 | 200.3683 | 203.5638 | 169.8617 | -4.1147 | 11.7189 |
| Tb927.11.260 | 0.0000 | 0.0000 | 2.5070 | 16.9118 | 23.0973 | 10.3187 | -4.1146 | 1.7003 |
| Tb927.11.6470 | 0.0000 | 0.0000 | 0.0000 | 23.5295 | 1.8478 | 0.3969 | -4.1090 | 0.8021 |
| Tb927.11.3660 | 0.0000 | 4.7593 | 0.0000 | 34.9266 | 29.8724 | 25.3999 | -4.0995 | 2.3924 |
| Tb927.9.1530 | 6.6435 | 0.0000 | 0.0000 | 24.6324 | 34.7999 | 35.7186 | -4.0955 | 2.4401 |
| Tb927.10.780 | 9.9653 | 0.0000 | 0.0000 | 45.5884 | 58.8210 | 38.4967 | -4.0868 | 3.3624 |
| Tb927.8.6850 | 0.0000 | 2.3796 | 10.0282 | 66.5443 | 80.6864 | 76.9934 | -4.0819 | 5.6418 |
| Tb927.5.3220 | 0.0000 | 0.0000 | 0.0000 | 11.3971 | 5.5433 | 8.3343 | -4.0802 | 1.2239 |
| Tb927.3.3010 | 0.0000 | 0.0000 | 2.5070 | 19.4854 | 8.3150 | 21.4311 | -4.0794 | 1.6287 |
| Tb927.11.1430 | 0.0000 | 0.0000 | 0.0000 | 11.3971 | 7.0832 | 6.7468 | -4.0782 | 1.2346 |
| Tb927.8.1665 | 0.0000 | 0.0000 | 0.0000 | 10.6618 | 12.9345 | 1.5875 | -4.0777 | 1.0347 |
| Tb927.10.6770 | 0.0000 | 0.0000 | 0.0000 | 8.4559 | 10.7787 | 5.9531 | -4.0773 | 1.2334 |
| Tb927.10.13890 | 0.0000 | 0.0000 | 0.0000 | 8.0883 | 8.6230 | 8.3343 | -4.0681 | 1.2546 |
| Tb927.10.8820 | 0.0000 | 0.0000 | 0.0000 | 6.6177 | 12.0106 | 6.3500 | -4.0656 | 1.2084 |
| Tb927.8.2735 | 0.0000 | 0.0000 | 0.0000 | 8.8236 | 11.7026 | 4.3656 | -4.0607 | 1.1750 |
| Tb927.6.1090 | 0.0000 | 4.7593 | 0.0000 | 34.5589 | 32.3362 | 20.6374 | -4.0594 | 2.2715 |
| Tb927.11.10490 | 0.0000 | 0.0000 | 0.0000 | 13.2353 | 4.9274 | 6.7468 | -4.0593 | 1.1687 |
| Tb927.4.2960 | 0.0000 | 0.0000 | 0.0000 | 8.8236 | 7.6991 | 8.3343 | -4.0569 | 1.2424 |
| Tb927.1.4490 | 3.3218 | 0.0000 | 0.0000 | 18.3824 | 17.5539 | 12.3031 | -4.0525 | 1.7063 |

| | | | | | | | | |
|---|---|---|---|---|---|---|---|---|
| Tb927.5.1800 | 0.0000 | 4.7593 | 0.0000 | 35.2942 | 23.0973 | 28.5749 | -4.0476 | 2.2902 |
| Tb927.11.15060 | 0.0000 | 0.0000 | 0.0000 | 6.9853 | 8.0070 | 9.5250 | -4.0369 | 1.2177 |
| Tb927.8.4720 | 0.0000 | 0.0000 | 0.0000 | 9.1912 | 7.6991 | 7.5406 | -4.0321 | 1.2175 |
| Tb927.7.6840 | 0.0000 | 0.0000 | 0.0000 | 4.4118 | 7.6991 | 12.3031 | -4.0304 | 1.1460 |
| Tb927.7.930 | 0.0000 | 0.0000 | 0.0000 | 10.2942 | 8.0070 | 5.9531 | -4.0220 | 1.1878 |
| Tb927.9.12030 | 0.0000 | 0.0000 | 2.5070 | 14.7059 | 23.0973 | 9.1281 | -4.0141 | 1.5771 |
| Tb927.9.15930 | 0.0000 | 0.0000 | 0.0000 | 9.9265 | 6.1593 | 7.9375 | -4.0072 | 1.1816 |
| Tb927.6.3710 | 0.0000 | 0.0000 | 0.0000 | 10.2942 | 6.1593 | 7.5406 | -4.0055 | 1.1770 |
| Tb927.2.4540 | 0.0000 | 0.0000 | 0.0000 | 15.8089 | 4.6195 | 3.1750 | -3.9821 | 1.0097 |
| Tb927.9.10310 | 3.3218 | 0.0000 | 0.0000 | 23.5295 | 9.5469 | 12.6999 | -3.9754 | 1.5478 |
| Tb927.3.640 | 0.0000 | 0.0000 | 0.0000 | 12.5000 | 7.3911 | 3.5719 | -3.9743 | 1.0754 |
| Tb927.10.13860 | 0.0000 | 0.0000 | 0.0000 | 9.5589 | 8.3150 | 5.5562 | -3.9723 | 1.1456 |
| Tb927.11.1660 | 0.0000 | 11.8982 | 0.0000 | 83.8238 | 33.8760 | 84.5340 | -3.9718 | 3.6011 |
| Tb927.10.130 | 0.0000 | 0.0000 | 2.5070 | 20.9560 | 13.5504 | 11.1124 | -3.9713 | 1.5850 |
| Tb927.9.8680 | 0.0000 | 0.0000 | 0.0000 | 3.6765 | 11.3946 | 8.3343 | -3.9713 | 1.0865 |
