## Supplementary material for "Forward genetic analysis of anti-trypanosomal nitroaromatic drugs reveals novel genes and pathways of survival": List of ORFs missing from TbIEL after Freeze/Thaw

| GENE ID | TbIEL_R1 | TbIEL_R2 | TbIEL_R3 | FT-R1 | FT-R2 | FT-R3 | Log2FC (FT/IEL) | -Log10 (DeSeqpadj) |
|---|---|---|---|---|---|---|---|---|
| Tb927.3.2240 | 378.2619 | 188.7649 | 242.1080 | 26.5721 | 0.0000 | 4.5870 | -4.6711 | 8.4391 |
| Tb927.3.2240 | 378.2619 | 188.7649 | 242.1080 | 26.5721 | 0.0000 | 4.5870 | -4.6711 | 8.4391 |
| Tb927.11.5855 | 295.0561 | 161.7086 | 122.4296 | 1.2653 | 0.0000 | 0.7645 | -7.9822 | 9.1615 |
| Tb927.10.5760 | 268.5011 | 164.2254 | 166.4492 | 0.0000 | 21.1219 | 13.7609 | -4.1432 | 6.6229 |
| Tb927.10.5130 | 250.7977 | 203.2368 | 196.7127 | 3.7960 | 1.9202 | 0.0000 | -7.0804 | 13.2049 |
| Tb927.11.4650 | 232.5042 | 83.0565 | 97.6686 | 68.3284 | 0.0000 | 50.4568 | -1.7833 | 0.8682 |
| Tb927.11.6330 | 221.8822 | 81.1689 | 145.8150 | 0.0000 | 61.4455 | 7.6450 | -2.7157 | 0.6189 |
| Tb927.10.330 | 202.4085 | 134.0231 | 77.0344 | 15.1841 | 0.0000 | 0.0000 | -4.7639 | 1.2177 |
| Tb927.10.330 | 202.4085 | 134.0231 | 77.0344 | 15.1841 | 0.0000 | 0.0000 | -4.7639 | 1.2177 |
| Tb927.8.6100 | 193.5568 | 88.7195 | 114.1759 | 0.0000 | 23.0421 | 30.5799 | -2.8773 | 2.2048 |
| Tb927.10.12640 | 190.0161 | 96.8993 | 233.8543 | 1.2653 | 0.0000 | 0.0000 | -8.6164 | 8.3916 |
| Tb927.11.8120 | 186.4755 | 133.3938 | 130.6833 | 20.2454 | 82.5674 | 0.0000 | -2.1421 | 0.4105 |
| Tb927.11.8120 | 186.4755 | 133.3938 | 130.6833 | 20.2454 | 82.5674 | 0.0000 | -2.1421 | 0.4105 |
| Tb927.4.3400 | 175.8534 | 76.7644 | 71.5319 | 0.0000 | 0.0000 | 0.0000 | -8.9039 | 7.7210 |
| Tb927.11.2190 | 167.0018 | 149.7535 | 86.6636 | 12.6534 | 0.0000 | 0.7645 | -4.9058 | 5.8341 |
| Tb927.11.2190 | 167.0018 | 149.7535 | 86.6636 | 12.6534 | 0.0000 | 0.7645 | -4.9058 | 5.8341 |
| Tb927.10.9840 | 165.8215 | 132.1354 | 90.7905 | 3.7960 | 0.0000 | 0.0000 | -6.7604 | 7.8589 |
| Tb927.11.11120 | 165.2314 | 87.4611 | 133.4345 | 12.6534 | 0.0000 | 13.7609 | -3.7686 | 5.1107 |
| Tb927.11.11120 | 165.2314 | 87.4611 | 133.4345 | 12.6534 | 0.0000 | 13.7609 | -3.7686 | 5.1107 |
| Tb927.9.10430 | 163.4611 | 140.9444 | 94.9173 | 232.8226 | 30.7228 | 0.0000 | -0.6000 | 0.0619 |
| Tb927.10.7925 | 159.3303 | 39.6406 | 82.5368 | 3.7960 | 0.0000 | 0.0000 | -6.2660 | 5.3256 |
| Tb927.11.7480 | 156.9698 | 41.5283 | 46.7709 | 0.0000 | 0.0000 | 39.7538 | -2.6096 | 0.3450 |
| Tb927.7.3620 | 156.3797 | 95.0116 | 46.7709 | 0.0000 | 0.0000 | 0.0000 | -8.7849 | 7.2977 |
| Tb927.11.11940 | 156.3797 | 212.6751 | 133.4345 | 0.0000 | 0.0000 | 0.0000 | -9.5351 | 10.1976 |
| Tb927.5.3790 | 152.2490 | 95.0116 | 152.6931 | 0.0000 | 19.2017 | 0.0000 | -4.4259 | 0.9446 |
| Tb927.9.13240 | 151.6588 | 9.4382 | 26.1367 | 2.5307 | 0.0000 | 11.4675 | -3.6381 | 1.6720 |
| Tb927.9.9780 | 149.2984 | 96.8993 | 136.1857 | 0.0000 | 1.9202 | 0.7645 | -7.3641 | 7.5613 |
| Tb927.11.520 | 145.7577 | 116.4050 | 189.8347 | 2.5307 | 0.0000 | 28.2864 | -3.7615 | 3.6148 |
| Tb927.9.9690 | 145.1676 | 54.1126 | 60.5270 | 1.2653 | 0.0000 | 0.7645 | -6.8295 | 5.4747 |
| Tb927.8.1890 | 143.9874 | 64.8093 | 122.4296 | 11.3881 | 0.0000 | 6.1160 | -4.1598 | 5.2728 |
| Tb927.8.1890 | 143.9874 | 64.8093 | 122.4296 | 11.3881 | 0.0000 | 6.1160 | -4.1598 | 5.2728 |
| Tb927.9.10630 | 143.3973 | 84.9442 | 56.4002 | 0.0000 | 5.7605 | 0.0000 | -6.1057 | 5.4556 |
| Tb927.3.3240 | 141.0368 | 49.0789 | 39.8928 | 0.0000 | 11.5210 | 0.7645 | -4.4345 | 3.0087 |
| Tb927.11.15200 | 139.8566 | 64.8093 | 41.2684 | 3.7960 | 1.9202 | 0.0000 | -5.5896 | 4.9378 |
| Tb927.10.13220 | 138.6764 | 110.1128 | 107.2979 | 0.0000 | 1.9202 | 0.0000 | -8.0717 | 7.1905 |
| Tb927.8.3600 | 136.9060 | 57.8879 | 66.0294 | 1.2653 | 0.0000 | 1.5290 | -6.3110 | 5.7833 |
| Tb927.11.6100 | 136.9060 | 249.7988 | 100.4198 | 0.0000 | 13.4412 | 0.7645 | -5.3767 | 6.7747 |
| Tb927.10.16030 | 133.9555 | 181.2143 | 83.9124 | 0.0000 | 0.0000 | 0.0000 | -9.2042 | 8.8491 |
| Tb927.6.3300 | 133.3654 | 25.7979 | 39.8928 | 2.5307 | 0.0000 | 0.0000 | -6.3405 | 3.9724 |
| Tb927.9.1790 | 132.1851 | 93.1240 | 44.0196 | 0.0000 | 28.8026 | 0.0000 | -3.2509 | 0.4885 |
| Tb927.11.1280 | 130.4148 | 74.2475 | 70.1563 | 0.0000 | 0.0000 | 0.7645 | -7.7160 | 6.0220 |
| Tb927.6.1090 | 127.4642 | 123.9556 | 103.1710 | 2.5307 | 1.9202 | 0.0000 | -6.5964 | 7.8589 |
| Tb927.11.9320 | 126.8741 | 112.6297 | 99.0442 | 0.0000 | 11.5210 | 0.0000 | -5.1872 | 4.9443 |
| Tb927.6.3650 | 125.6939 | 35.2361 | 71.5319 | 0.0000 | 1.9202 | 2.2935 | -5.7274 | 5.0408 |
| Tb927.6.4330 | 124.5137 | 49.7081 | 96.2929 | 31.6335 | 0.0000 | 0.0000 | -3.0943 | 0.4683 |
| Tb927.6.4330 | 124.5137 | 49.7081 | 96.2929 | 31.6335 | 0.0000 | 0.0000 | -3.0943 | 0.4683 |
| Tb927.7.6660 | 122.1532 | 106.9668 | 140.3126 | 0.0000 | 32.6429 | 0.7645 | -3.5617 | 2.1851 |
| Tb927.11.570 | 119.7928 | 127.7309 | 90.7905 | 0.0000 | 1.9202 | 0.0000 | -7.9984 | 6.9565 |
| Tb927.8.7560 | 119.2027 | 148.4950 | 83.9124 | 0.0000 | 19.2017 | 0.0000 | -4.2403 | 0.8756 |
| Tb927.10.12010 | 118.0224 | 13.8428 | 41.2684 | 0.0000 | 5.7605 | 0.7645 | -4.9716 | 2.9030 |
| Tb927.9.8210 | 116.8422 | 102.5622 | 31.6391 | 18.9801 | 0.0000 | 0.0000 | -3.7243 | 1.8610 |
| Tb927.9.8210 | 116.8422 | 102.5622 | 31.6391 | 18.9801 | 0.0000 | 0.0000 | -3.7243 | 1.8610 |
| Tb927.9.12890 | 116.2521 | 37.7530 | 63.2782 | 0.0000 | 19.2017 | 17.5834 | -2.5699 | 1.3461 |
| Tb927.5.3410 | 115.6620 | 55.3710 | 78.4100 | 55.6750 | 0.0000 | 46.6343 | -1.2677 | 0.4555 |
| Tb927.10.3660 | 115.6620 | 33.3485 | 165.0736 | 0.0000 | 0.0000 | 0.0000 | -8.8506 | 7.1572 |
| Tb927.8.6890 | 112.7114 | 33.3485 | 55.0245 | 1.2653 | 0.0000 | 0.0000 | -7.2397 | 4.7401 |
| Tb927.8.1080 | 112.1213 | 69.2138 | 30.2635 | 0.0000 | 0.0000 | 0.0000 | -8.2907 | 5.8461 |
| Tb927.11.8730 | 111.5312 | 108.2252 | 63.2782 | 21.5108 | 0.0000 | 0.0000 | -3.7153 | 2.0674 |
| Tb927.11.8730 | 111.5312 | 108.2252 | 63.2782 | 21.5108 | 0.0000 | 0.0000 | -3.7153 | 2.0674 |
| Tb927.11.12610 | 110.9411 | 55.3710 | 50.8977 | 40.4909 | 3.8403 | 0.0000 | -2.2963 | 0.8199 |
| Tb927.11.12610 | 110.9411 | 55.3710 | 50.8977 | 40.4909 | 3.8403 | 0.0000 | -2.2963 | 0.8199 |
| Tb927.10.6120 | 110.9411 | 48.4496 | 55.0245 | 2.5307 | 0.0000 | 12.9964 | -3.6448 | 2.6268 |
| Tb927.7.1940 | 110.3510 | 37.7530 | 27.5123 | 0.0000 | 24.9622 | 0.0000 | -2.8952 | 0.9035 |
| Tb927.10.8375 | 110.3510 | 128.3601 | 13.7561 | 0.0000 | 0.0000 | 0.0000 | -8.5455 | 5.8418 |
| Tb927.11.435 | 109.1708 | 8.8090 | 94.9173 | 0.0000 | 11.5210 | 0.0000 | -4.3849 | 2.0570 |
| Tb927.11.11270 | 109.1708 | 68.5846 | 15.1317 | 11.3881 | 0.0000 | 0.7645 | -3.9815 | 2.1801 |
| Tb927.11.11270 | 109.1708 | 68.5846 | 15.1317 | 11.3881 | 0.0000 | 0.7645 | -3.9815 | 2.1801 |

| | | | | | | | | |
|---|---|---|---|---|---|---|---|---|
| Tb927.6.2510 | 109.1708 | 29.5732 | 39.8928 | 0.0000 | 0.0000 | 1.5290 | -6.3948 | 3.9610 |
| Tb927.10.14650 | 108.5806 | 102.5622 | 50.8977 | 31.6335 | 0.0000 | 50.4568 | -1.6475 | 0.6997 |
| Tb927.10.14650 | 108.5806 | 102.5622 | 50.8977 | 31.6335 | 0.0000 | 50.4568 | -1.6475 | 0.6997 |
| Tb927.11.2740 | 107.4004 | 120.1803 | 71.5319 | 0.0000 | 9.6009 | 0.0000 | -5.3060 | 4.8176 |
| Tb927.7.5310 | 107.4004 | 57.8879 | 50.8977 | 1.2653 | 0.0000 | 0.0000 | -7.3482 | 5.1536 |
| Tb927.2.3080 | 106.2202 | 58.5171 | 88.0393 | 37.9602 | 0.0000 | 0.0000 | -2.7338 | 0.3762 |
| Tb927.2.3080 | 106.2202 | 58.5171 | 88.0393 | 37.9602 | 0.0000 | 0.0000 | -2.7338 | 0.3762 |
| Tb927.11.3420 | 106.2202 | 41.5283 | 60.5270 | 0.0000 | 3.8403 | 1.5290 | -5.4444 | 4.7394 |
| Tb927.10.13590 | 105.6301 | 10.0675 | 35.7660 | 0.0000 | 3.8403 | 0.0000 | -5.7112 | 2.7208 |
| Tb927.11.16470 | 104.4499 | 106.3375 | 63.2782 | 0.0000 | 0.0000 | 0.0000 | -8.6618 | 7.3583 |
| Tb927.7.4390 | 103.8597 | 124.5848 | 129.3077 | 0.0000 | 0.0000 | 0.0000 | -9.0417 | 8.6689 |
| Tb927.11.4570 | 102.6795 | 72.3599 | 71.5319 | 0.0000 | 0.0000 | 48.1633 | -2.3424 | 0.2992 |
| Tb927.8.6360 | 101.4993 | 25.7979 | 64.6538 | 15.1841 | 0.0000 | 0.0000 | -3.6565 | 1.6297 |
| Tb927.8.6360 | 101.4993 | 25.7979 | 64.6538 | 15.1841 | 0.0000 | 0.0000 | -3.6565 | 1.6297 |
| Tb927.6.4950 | 101.4993 | 30.8316 | 31.6391 | 0.0000 | 1.9202 | 0.0000 | -6.9441 | 4.0156 |
| Tb927.8.8235 | 100.9092 | 50.9665 | 46.7709 | 0.0000 | 7.6807 | 34.4024 | -2.2002 | 0.8833 |
| Tb927.2.4150 | 100.3191 | 62.2924 | 44.0196 | 1.2653 | 1.9202 | 0.0000 | -6.3769 | 4.7556 |
| Tb927.3.5330 | 100.3191 | 32.0900 | 81.1612 | 0.0000 | 0.0000 | 0.0000 | -8.2974 | 5.9583 |
| Tb927.4.3780 | 99.7290 | 19.5057 | 39.8928 | 0.0000 | 0.0000 | 2.2935 | -5.7418 | 3.3077 |
| Tb927.4.2370 | 99.7290 | 27.0563 | 45.3952 | 0.0000 | 0.0000 | 0.0000 | -7.9901 | 5.1195 |
| Tb927.6.2670 | 99.1389 | 6.9214 | 53.6489 | 36.6949 | 0.0000 | 0.0000 | -2.1190 | 0.4787 |
| Tb927.6.2670 | 99.1389 | 6.9214 | 53.6489 | 36.6949 | 0.0000 | 0.0000 | -2.1190 | 0.4787 |
| Tb927.7.6465 | 98.5487 | 90.6071 | 123.8052 | 31.6335 | 84.4876 | 0.0000 | -1.4512 | 0.4839 |
| Tb927.7.6465 | 98.5487 | 90.6071 | 123.8052 | 31.6335 | 84.4876 | 0.0000 | -1.4512 | 0.4839 |
| Tb927.7.2660 | 97.9586 | 136.5399 | 77.0344 | 45.5522 | 0.0000 | 0.0000 | -2.7728 | 0.3687 |
| Tb927.3.1340 | 97.3685 | 68.5846 | 38.5172 | 7.5920 | 0.0000 | 0.0000 | -4.7654 | 3.2818 |
| Tb927.11.11240 | 97.3685 | 151.0119 | 24.7610 | 1.2653 | 1.9202 | 0.0000 | -6.7716 | 5.1412 |
| Tb927.11.620 | 96.7784 | 20.1349 | 57.7758 | 0.0000 | 0.0000 | 0.7645 | -7.0646 | 4.1864 |
| Tb927.3.2990 | 96.1883 | 14.4720 | 13.7561 | 15.1841 | 0.0000 | 0.0000 | -3.0345 | 0.8485 |
| Tb927.3.2990 | 96.1883 | 14.4720 | 13.7561 | 15.1841 | 0.0000 | 0.0000 | -3.0345 | 0.8485 |
| Tb927.11.3320 | 96.1883 | 33.9777 | 28.8879 | 0.0000 | 13.4412 | 0.0000 | -3.7208 | 1.4903 |
| Tb927.11.9840 | 96.1883 | 100.0454 | 41.2684 | 0.0000 | 0.0000 | 0.7645 | -7.5092 | 5.4270 |
| Tb927.10.9440 | 95.5982 | 69.2138 | 26.1367 | 0.0000 | 0.0000 | 0.0000 | -8.1428 | 5.4856 |
| Tb927.6.3480 | 95.0081 | 82.4273 | 96.2929 | 3.7960 | 0.0000 | 0.0000 | -6.2391 | 6.0595 |
| Tb927.4.540 | 93.8278 | 85.5734 | 50.8977 | 0.0000 | 0.0000 | 0.7645 | -7.4632 | 5.4556 |
| Tb927.5.2840 | 93.2377 | 86.2026 | 17.8830 | 0.0000 | 0.0000 | 48.9278 | -2.0006 | 0.2198 |
| Tb927.3.3010 | 93.2377 | 45.3036 | 78.4100 | 0.0000 | 13.4412 | 3.0580 | -3.8505 | 2.9343 |
| Tb927.7.5600 | 92.0575 | 30.8316 | 74.2831 | 0.0000 | 0.0000 | 9.1740 | -4.2260 | 2.6036 |
| Tb927.8.3840 | 89.6971 | 33.9777 | 85.2880 | 0.0000 | 3.8403 | 28.2864 | -2.6398 | 1.1613 |
| Tb927.4.360 | 88.5168 | 57.2587 | 52.2733 | 0.0000 | 0.0000 | 0.7645 | -7.2450 | 4.9814 |
| Tb927.10.12850 | 87.9267 | 93.1240 | 50.8977 | 0.0000 | 32.6429 | 22.1704 | -2.0988 | 0.9755 |
| Tb927.9.10310 | 87.3366 | 51.5957 | 50.8977 | 0.0000 | 0.0000 | 0.7645 | -7.1841 | 4.8231 |
| Tb927.3.1260 | 85.5663 | 64.1801 | 52.2733 | 0.0000 | 0.0000 | 0.0000 | -8.2210 | 6.0925 |
| Tb927.11.4680 | 84.9762 | 19.5057 | 68.7807 | 1.2653 | 1.9202 | 0.0000 | -6.0848 | 3.8273 |
| Tb927.11.260 | 84.9762 | 86.8318 | 46.7709 | 0.0000 | 0.0000 | 0.0000 | -8.3360 | 6.3437 |
| Tb927.9.1365 | 84.3860 | 52.2249 | 56.4002 | 11.3881 | 0.0000 | 0.0000 | -4.0839 | 2.3202 |
| Tb927.9.1365 | 84.3860 | 52.2249 | 56.4002 | 11.3881 | 0.0000 | 0.0000 | -4.0839 | 2.3202 |
| Tb927.10.11910 | 84.3860 | 11.3259 | 8.2537 | 1.2653 | 0.0000 | 0.0000 | -6.2770 | 2.4594 |
| Tb927.10.6610 | 84.3860 | 43.4159 | 45.3952 | 1.2653 | 0.0000 | 0.0000 | -7.0251 | 4.4823 |
| Tb927.11.14165 | 84.3860 | 70.4722 | 61.9026 | 0.0000 | 0.0000 | 0.0000 | -8.3217 | 6.4387 |
| Tb927.8.1470 | 83.7959 | 54.1126 | 34.3903 | 0.0000 | 11.5210 | 74.9207 | -0.9770 | 0.2227 |
| Tb927.8.4270 | 83.2058 | 32.0900 | 45.3952 | 0.0000 | 3.8403 | 0.0000 | -5.8869 | 3.5089 |
| Tb927.9.9430 | 83.2058 | 27.6855 | 55.0245 | 1.2653 | 0.0000 | 0.0000 | -6.9590 | 4.2198 |
| Tb927.11.10620 | 83.2058 | 36.4945 | 63.2782 | 0.0000 | 0.0000 | 0.7645 | -7.1289 | 4.6469 |
| Tb927.11.410 | 82.6157 | 93.1240 | 104.5466 | 0.0000 | 0.0000 | 0.0000 | -8.6892 | 7.5613 |
| Tb927.11.2250 | 82.0256 | 42.1575 | 28.8879 | 0.0000 | 0.0000 | 0.7645 | -6.8786 | 4.0232 |
| Tb927.10.12610 | 82.0256 | 103.8207 | 90.7905 | 0.0000 | 7.6807 | 2.2935 | -4.9876 | 5.8904 |
| Tb927.10.5840 | 81.4355 | 64.8093 | 26.1367 | 0.0000 | 0.0000 | 11.4675 | -3.7591 | 1.8622 |
| Tb927.5.3760 | 81.4355 | 44.6744 | 27.5123 | 0.0000 | 1.9202 | 0.0000 | -6.8515 | 3.9758 |
| Tb927.8.2185 | 80.8454 | 44.0451 | 24.7610 | 0.0000 | 0.0000 | 1.5290 | -6.1465 | 3.5456 |
| Tb927.5.1770 | 80.8454 | 115.7758 | 101.7954 | 0.0000 | 11.5210 | 1.5290 | -4.7485 | 5.0703 |
| Tb927.11.6710 | 80.2553 | 2.5169 | 27.5123 | 0.0000 | 1.9202 | 3.0580 | -4.4138 | 1.6950 |
| Tb927.10.5060 | 80.2553 | 72.9891 | 39.8928 | 0.0000 | 0.0000 | 0.0000 | -8.1577 | 5.8341 |
| Tb927.11.7702 | 79.0750 | 47.1912 | 37.1416 | 12.6534 | 0.0000 | 0.0000 | -3.6905 | 1.6659 |
| Tb927.11.7702 | 79.0750 | 47.1912 | 37.1416 | 12.6534 | 0.0000 | 0.0000 | -3.6905 | 1.6659 |
| Tb927.7.4360 | 79.0750 | 35.8653 | 52.2733 | 1.2653 | 0.0000 | 2.2935 | -5.3102 | 4.0666 |
| Tb927.7.4250 | 79.0750 | 82.4273 | 75.6587 | 0.0000 | 0.0000 | 2.2935 | -6.2397 | 5.4835 |
| Tb927.10.8580 | 77.8948 | 45.3036 | 59.1514 | 0.0000 | 1.9202 | 3.8225 | -4.8608 | 4.1155 |
| Tb927.8.7770 | 77.3047 | 46.5620 | 24.7610 | 0.0000 | 0.0000 | 0.0000 | -7.7809 | 4.7512 |
| Tb927.4.1420 | 76.7146 | 74.2475 | 41.2684 | 6.3267 | 1.9202 | 0.0000 | -4.6283 | 3.5798 |

| | | | | | | | | |
|---|---|---|---|---|---|---|---|---|
| Tb927.4.4180 | 76.7146 | 70.4722 | 8.2537 | 0.0000 | 0.0000 | 0.0000 | -7.8468 | 4.3508 |
| Tb927.3.1970 | 76.1245 | 10.0675 | 44.0196 | 0.0000 | 0.0000 | 0.0000 | -7.5849 | 3.9625 |
| Tb927.11.7850 | 75.5344 | 83.0565 | 15.1317 | 0.0000 | 0.0000 | 26.7574 | -2.6388 | 0.8168 |
| Tb927.10.3410 | 75.5344 | 74.8767 | 33.0147 | 0.0000 | 11.5210 | 0.7645 | -4.1016 | 2.4918 |
| Tb927.11.13980 | 75.5344 | 52.2249 | 17.8830 | 0.0000 | 1.9202 | 0.7645 | -5.9633 | 3.4759 |
| Tb927.6.4530 | 74.9443 | 134.0231 | 26.1367 | 0.0000 | 5.7605 | 25.2284 | -2.8740 | 1.4171 |
| Tb927.11.15100 | 74.9443 | 17.6181 | 17.8830 | 0.0000 | 0.0000 | 0.0000 | -7.3523 | 3.5629 |
| Tb927.11.5840 | 74.9443 | 56.0002 | 56.4002 | 0.0000 | 1.9202 | 0.0000 | -7.1387 | 4.8176 |
| Tb927.11.6780 | 74.3541 | 67.9554 | 35.7660 | 0.0000 | 1.9202 | 1.5290 | -5.7191 | 4.3522 |
| Tb927.7.4240 | 73.7640 | 85.5734 | 82.5368 | 0.0000 | 0.0000 | 1.5290 | -6.7901 | 5.4933 |
| Tb927.10.8710 | 73.1739 | 13.8428 | 61.9026 | 0.0000 | 0.0000 | 0.0000 | -7.7763 | 4.4823 |
| Tb927.11.16120 | 73.1739 | 52.8542 | 81.1612 | 3.7960 | 0.0000 | 1.5290 | -5.1888 | 5.0325 |
| Tb927.4.4050 | 71.9937 | 24.5394 | 30.2635 | 31.6335 | 11.5210 | 0.0000 | -1.5699 | 0.4114 |
| Tb927.4.4050 | 71.9937 | 24.5394 | 30.2635 | 31.6335 | 11.5210 | 0.0000 | -1.5699 | 0.4114 |
| Tb927.5.600 | 71.9937 | 15.7304 | 35.7660 | 7.5920 | 0.0000 | 5.3515 | -3.1847 | 1.5327 |
| Tb927.11.9950 | 71.4036 | 57.2587 | 145.8150 | 34.1642 | 17.2815 | 0.0000 | -2.4320 | 1.1330 |
| Tb927.11.9950 | 71.4036 | 57.2587 | 145.8150 | 34.1642 | 17.2815 | 0.0000 | -2.4320 | 1.1330 |
| Tb927.10.15810 | 70.8135 | 35.2361 | 31.6391 | 0.0000 | 3.8403 | 3.8225 | -4.1659 | 2.6761 |
| Tb927.10.130 | 70.2234 | 52.2249 | 66.0294 | 0.0000 | 0.0000 | 0.7645 | -7.1703 | 4.8822 |
| Tb927.7.6170 | 69.6332 | 22.0226 | 22.0098 | 30.3682 | 0.0000 | 2.2935 | -1.7953 | 0.4672 |
| Tb927.7.6170 | 69.6332 | 22.0226 | 22.0098 | 30.3682 | 0.0000 | 2.2935 | -1.7953 | 0.4672 |
| Tb927.7.5480 | 69.6332 | 16.9888 | 46.7709 | 0.0000 | 11.5210 | 0.7645 | -3.5999 | 1.5445 |
| Tb927.10.2070 | 69.6332 | 11.9551 | 78.4100 | 8.8574 | 0.0000 | 0.0000 | -4.1719 | 1.8876 |
| Tb927.10.11700 | 69.0431 | 15.7304 | 55.0245 | 0.0000 | 28.8026 | 0.0000 | -2.3385 | 0.5749 |
| Tb927.10.12110 | 69.0431 | 59.1463 | 35.7660 | 3.7960 | 0.0000 | 0.0000 | -5.4769 | 3.6267 |
| Tb927.8.1030 | 68.4530 | 66.6969 | 71.5319 | 2.5307 | 0.0000 | 0.0000 | -6.4143 | 4.8644 |
| Tb927.11.14270 | 67.8629 | 3.1461 | 4.1268 | 0.0000 | 0.0000 | 0.0000 | -6.7979 | 2.0902 |
| Tb927.11.12950 | 67.8629 | 84.9442 | 85.2880 | 0.0000 | 0.0000 | 6.1160 | -4.9755 | 4.5514 |
| Tb927.6.1270 | 67.8629 | 16.9888 | 61.9026 | 0.0000 | 0.0000 | 0.0000 | -7.7549 | 4.5524 |
| Tb927.10.13260 | 67.2728 | 12.5843 | 24.7610 | 7.5920 | 0.0000 | 0.7645 | -3.6318 | 1.4320 |
| Tb927.10.4520 | 66.6827 | 49.0789 | 37.1416 | 0.0000 | 26.8824 | 43.5763 | -1.1117 | 0.2973 |
| Tb927.7.2400 | 66.6827 | 5.0337 | 39.8928 | 0.0000 | 0.0000 | 0.0000 | -7.3620 | 3.3287 |
| Tb927.9.3490 | 66.0926 | 50.3373 | 16.5074 | 2.5307 | 0.0000 | 0.0000 | -5.7510 | 2.9781 |
| Tb927.9.8570 | 66.0926 | 7.5506 | 107.2979 | 0.0000 | 0.0000 | 0.7645 | -7.1116 | 3.8384 |
| Tb927.4.1780 | 65.5025 | 28.3147 | 46.7709 | 6.3267 | 1.9202 | 0.0000 | -4.1579 | 2.3857 |
| Tb927.10.1290 | 65.5025 | 47.1912 | 11.0049 | 0.0000 | 1.9202 | 0.0000 | -6.5352 | 3.1509 |
| Tb927.2.4540 | 65.5025 | 18.2473 | 20.6342 | 0.0000 | 0.0000 | 0.0000 | -7.2701 | 3.5095 |
| Tb927.8.5970 | 65.5025 | 66.6969 | 42.6440 | 0.0000 | 5.7605 | 0.0000 | -5.3315 | 3.5430 |
| Tb927.9.8060 | 65.5025 | 52.2249 | 22.0098 | 0.0000 | 1.9202 | 0.0000 | -6.7143 | 3.7076 |
| Tb927.4.4660 | 65.5025 | 55.3710 | 64.6538 | 0.0000 | 0.0000 | 0.0000 | -8.0949 | 5.8341 |
| Tb927.11.6690 | 65.5025 | 95.0116 | 55.0245 | 0.0000 | 0.0000 | 0.0000 | -8.3143 | 6.3437 |
| Tb927.5.2750 | 64.9123 | 27.0563 | 24.7610 | 0.0000 | 0.0000 | 33.6379 | -1.7522 | 0.3773 |
| Tb927.3.1330 | 64.9123 | 47.1912 | 34.3903 | 2.5307 | 0.0000 | 0.0000 | -5.9011 | 3.5349 |
| Tb927.3.2960 | 64.9123 | 81.7981 | 85.2880 | 0.0000 | 0.0000 | 0.7645 | -7.4677 | 5.5483 |
| Tb927.10.6490 | 64.9123 | 45.3036 | 75.6587 | 0.0000 | 0.0000 | 0.0000 | -8.0956 | 5.7690 |
| Tb927.11.13730 | 64.9123 | 89.3487 | 66.0294 | 0.0000 | 0.0000 | 0.0000 | -8.3443 | 6.4917 |
| Tb927.10.3160 | 64.3222 | 37.1238 | 12.3805 | 0.0000 | 3.8403 | 0.0000 | -5.2949 | 2.2953 |
| Tb927.8.2300 | 64.3222 | 91.2364 | 50.8977 | 1.2653 | 0.0000 | 1.5290 | -5.9778 | 5.0512 |
| Tb927.10.10370 | 63.7321 | 60.4048 | 60.5270 | 16.4494 | 7.6807 | 0.0000 | -2.9744 | 1.5720 |
| Tb927.10.10370 | 63.7321 | 60.4048 | 60.5270 | 16.4494 | 7.6807 | 0.0000 | -2.9744 | 1.5720 |
| Tb927.11.16690 | 63.7321 | 48.4496 | 30.2635 | 0.0000 | 0.0000 | 0.0000 | -7.7184 | 4.7556 |
| Tb927.7.600 | 63.1420 | 48.4496 | 60.5270 | 20.2454 | 0.0000 | 38.9893 | -1.4999 | 0.5450 |
| Tb927.7.600 | 63.1420 | 48.4496 | 60.5270 | 20.2454 | 0.0000 | 38.9893 | -1.4999 | 0.5450 |
| Tb927.4.1830 | 63.1420 | 58.5171 | 28.8879 | 0.0000 | 7.6807 | 0.0000 | -4.5819 | 2.4054 |
| Tb927.7.4380 | 63.1420 | 41.5283 | 68.7807 | 0.0000 | 0.0000 | 0.0000 | -7.9962 | 5.4856 |
| Tb927.9.14190 | 62.5519 | 35.2361 | 24.7610 | 0.0000 | 1.9202 | 0.0000 | -6.5223 | 3.3827 |
| Tb927.11.13780 | 61.9618 | 33.9777 | 27.5123 | 0.0000 | 11.5210 | 0.7645 | -3.4945 | 1.4916 |
| Tb927.11.15440 | 61.9618 | 25.1686 | 22.0098 | 0.0000 | 0.0000 | 0.0000 | -7.3345 | 3.7525 |
| Tb927.3.1730 | 61.3717 | 18.2473 | 34.3903 | 0.0000 | 0.0000 | 0.7645 | -6.4523 | 3.1639 |
| Tb927.9.2160 | 61.3717 | 5.0337 | 63.2782 | 0.0000 | 0.0000 | 0.0000 | -7.5754 | 3.6926 |
| Tb927.11.11075 | 61.3717 | 54.7418 | 105.9222 | 0.0000 | 0.0000 | 0.0000 | -8.3497 | 6.3636 |
| Tb927.1.4470 | 60.7816 | 23.2810 | 83.9124 | 35.4295 | 0.0000 | 78.7432 | -0.5342 | 0.1108 |
| Tb927.1.4470 | 60.7816 | 23.2810 | 83.9124 | 35.4295 | 0.0000 | 78.7432 | -0.5342 | 0.1108 |
| Tb927.3.640 | 60.7816 | 27.6855 | 13.7561 | 1.2653 | 0.0000 | 14.5254 | -2.6034 | 0.8199 |
| Tb927.11.4870 | 60.7816 | 4.4045 | 17.8830 | 1.2653 | 0.0000 | 0.0000 | -5.9475 | 2.0834 |
| Tb927.11.10490 | 60.7816 | 27.6855 | 46.7709 | 1.2653 | 0.0000 | 0.7645 | -5.8874 | 3.5144 |
| Tb927.10.260 | 60.7816 | 31.4608 | 37.1416 | 0.0000 | 1.9202 | 0.0000 | -6.5993 | 3.5979 |
| Tb927.11.5460 | 60.7816 | 65.4385 | 9.6293 | 0.0000 | 0.0000 | 0.0000 | -7.6526 | 4.0970 |
| Tb927.8.770 | 60.7816 | 49.0789 | 70.1563 | 1.2653 | 0.0000 | 0.0000 | -7.0775 | 4.7187 |
| Tb927.11.10550 | 60.1914 | 21.3934 | 11.0049 | 0.0000 | 21.1219 | 0.0000 | -2.2057 | 0.4561 |

| | | | | | | | | |
|---|---|---|---|---|---|---|---|---|
| Tb927.9.17940 | 60.1914 | 61.6632 | 41.2684 | 1.2653 | 0.0000 | 0.0000 | -6.9391 | 4.3792 |
| Tb927.3.1160 | 60.1914 | 28.9439 | 42.6440 | 0.0000 | 0.0000 | 0.0000 | -7.6025 | 4.4907 |
| Tb927.11.4450 | 60.1914 | 36.4945 | 66.0294 | 0.0000 | 0.0000 | 0.0000 | -7.9037 | 5.2395 |
| Tb927.9.13310 | 59.6013 | 77.3936 | 26.1367 | 59.4710 | 0.0000 | 66.5112 | -0.3632 | 0.0709 |
| Tb927.10.13310 | 59.6013 | 40.2698 | 68.7807 | 12.6534 | 0.0000 | 10.7030 | -2.7827 | 1.7124 |
| Tb927.10.13310 | 59.6013 | 40.2698 | 68.7807 | 12.6534 | 0.0000 | 10.7030 | -2.7827 | 1.7124 |
| Tb927.6.660 | 59.6013 | 121.4387 | 50.8977 | 0.0000 | 0.0000 | 16.8189 | -3.6612 | 2.0014 |
| Tb927.5.3640 | 59.6013 | 21.3934 | 27.5123 | 1.2653 | 0.0000 | 0.0000 | -6.3430 | 3.0356 |
| Tb927.3.5150 | 58.4211 | 10.0675 | 5.5025 | 1.2653 | 0.0000 | 0.7645 | -5.0360 | 1.6695 |
| Tb927.10.6580 | 58.4211 | 25.1686 | 39.8928 | 0.0000 | 0.0000 | 0.0000 | -7.5087 | 4.2382 |
| Tb927.11.430 | 58.4211 | 51.5957 | 24.7610 | 0.0000 | 0.0000 | 0.0000 | -7.6394 | 4.5179 |
| Tb927.10.6190 | 58.4211 | 44.6744 | 66.0294 | 0.0000 | 0.0000 | 0.0000 | -7.9599 | 5.4556 |
| Tb927.11.5710 | 57.8310 | 25.1686 | 5.5025 | 5.0614 | 0.0000 | 0.0000 | -4.1387 | 1.3196 |
| Tb927.6.3750 | 57.8310 | 30.2024 | 48.1465 | 0.0000 | 7.6807 | 0.0000 | -4.4220 | 2.1520 |
| Tb927.10.11940 | 57.8310 | 69.2138 | 39.8928 | 0.0000 | 1.9202 | 8.4095 | -3.8797 | 2.5652 |
| Tb927.3.1940 | 57.2409 | 89.3487 | 82.5368 | 0.0000 | 32.6429 | 68.0402 | -1.1749 | 0.3572 |
| Tb927.7.4530 | 57.2409 | 78.6520 | 50.8977 | 0.0000 | 23.0421 | 0.0000 | -3.1156 | 1.1374 |
| Tb927.11.14540 | 57.2409 | 37.7530 | 38.5172 | 2.5307 | 0.0000 | 14.5254 | -2.8567 | 1.3086 |
| Tb927.8.3420 | 57.2409 | 34.6069 | 23.3854 | 10.1227 | 0.0000 | 0.7645 | -3.3945 | 1.4436 |
| Tb927.8.3420 | 57.2409 | 34.6069 | 23.3854 | 10.1227 | 0.0000 | 0.7645 | -3.3945 | 1.4436 |
| Tb927.3.5660 | 57.2409 | 72.3599 | 108.6735 | 30.3682 | 0.0000 | 6.8805 | -2.6535 | 1.5262 |
| Tb927.3.5660 | 57.2409 | 72.3599 | 108.6735 | 30.3682 | 0.0000 | 6.8805 | -2.6535 | 1.5262 |
| Tb927.3.1540 | 57.2409 | 24.5394 | 93.5417 | 0.0000 | 13.4412 | 0.0000 | -3.8641 | 1.6921 |
| Tb927.11.8820 | 57.2409 | 8.1798 | 39.8928 | 0.0000 | 0.0000 | 0.7645 | -6.3374 | 2.7493 |
| Tb927.1.5180 | 56.6508 | 76.1352 | 68.7807 | 22.7761 | 0.0000 | 0.0000 | -3.1412 | 1.2675 |
| Tb927.1.5180 | 56.6508 | 76.1352 | 68.7807 | 22.7761 | 0.0000 | 0.0000 | -3.1412 | 1.2675 |
| Tb927.11.3150 | 56.6508 | 57.2587 | 97.6686 | 0.0000 | 1.9202 | 0.0000 | -7.3090 | 5.1195 |
| Tb927.8.4535 | 56.6508 | 61.0340 | 92.1661 | 0.0000 | 0.0000 | 0.0000 | -8.2694 | 6.2376 |
| Tb927.10.2640 | 56.6508 | 95.0116 | 96.2929 | 0.0000 | 0.0000 | 0.0000 | -8.5118 | 6.9278 |
| Tb927.4.3900 | 56.0607 | 64.8093 | 15.1317 | 40.4909 | 19.2017 | 0.0000 | -1.2047 | 0.2761 |
| Tb927.4.3900 | 56.0607 | 64.8093 | 15.1317 | 40.4909 | 19.2017 | 0.0000 | -1.2047 | 0.2761 |
| Tb927.1.3390 | 56.0607 | 22.0226 | 23.3854 | 0.0000 | 34.5631 | 0.0000 | -1.6006 | 0.2916 |
| Tb927.11.12680 | 56.0607 | 56.6295 | 52.2733 | 17.7148 | 0.0000 | 0.0000 | -3.2153 | 1.2617 |
| Tb927.11.12680 | 56.0607 | 56.6295 | 52.2733 | 17.7148 | 0.0000 | 0.0000 | -3.2153 | 1.2617 |
| Tb927.5.3370 | 56.0607 | 45.9328 | 13.7561 | 0.0000 | 7.6807 | 0.0000 | -4.1518 | 1.6149 |
| Tb927.11.13910 | 56.0607 | 5.0337 | 74.2831 | 0.0000 | 0.0000 | 0.0000 | -7.6361 | 3.7733 |
| Tb927.7.4180 | 55.4705 | 2.5169 | 42.6440 | 0.0000 | 0.0000 | 0.0000 | -7.2111 | 2.9030 |
| Tb927.9.13480 | 55.4705 | 33.9777 | 19.2586 | 0.0000 | 0.0000 | 0.0000 | -7.3295 | 3.7733 |
| Tb927.10.1820 | 55.4705 | 67.9554 | 75.6587 | 0.0000 | 5.7605 | 0.0000 | -5.5452 | 4.1261 |
| Tb927.10.3070 | 54.8804 | 3.7753 | 15.1317 | 0.0000 | 0.0000 | 0.0000 | -6.7691 | 2.3056 |
| Tb927.1.2160 | 54.8804 | 71.7306 | 26.1367 | 0.0000 | 0.0000 | 1.5290 | -6.1712 | 3.6733 |
| Tb927.11.730 | 54.8804 | 52.8542 | 74.2831 | 3.7960 | 0.0000 | 0.0000 | -5.6281 | 4.1219 |
| Tb927.5.2040 | 54.8804 | 109.4836 | 49.5221 | 0.0000 | 0.0000 | 3.8225 | -5.4506 | 4.4805 |
| Tb927.9.8550 | 54.2903 | 29.5732 | 26.1367 | 0.0000 | 0.0000 | 0.7645 | -6.4026 | 3.1764 |
| Tb927.11.1000 | 54.2903 | 19.5057 | 42.6440 | 1.2653 | 0.0000 | 0.0000 | -6.4421 | 3.2505 |
| Tb927.10.10990 | 53.7002 | 24.5394 | 34.3903 | 16.4494 | 3.8403 | 0.0000 | -2.4905 | 0.8271 |
| Tb927.10.10990 | 53.7002 | 24.5394 | 34.3903 | 16.4494 | 3.8403 | 0.0000 | -2.4905 | 0.8271 |
| Tb927.10.11030 | 53.7002 | 1.2584 | 13.7561 | 0.0000 | 0.0000 | 0.0000 | -6.6660 | 1.9883 |
| Tb927.8.4310 | 53.7002 | 28.9439 | 37.1416 | 1.2653 | 0.0000 | 0.0000 | -6.4867 | 3.4271 |
| Tb927.11.11385 | 52.5200 | 27.6855 | 49.5221 | 5.0614 | 0.0000 | 1.5290 | -4.2384 | 2.6774 |
| Tb927.10.13800 | 52.5200 | 22.0226 | 45.3952 | 0.0000 | 0.0000 | 0.0000 | -7.4648 | 4.1268 |
| Tb927.4.4390 | 52.5200 | 114.5174 | 86.6636 | 0.0000 | 0.0000 | 0.0000 | -8.5464 | 6.9278 |
| Tb927.5.1040 | 51.9299 | 41.5283 | 33.0147 | 0.0000 | 26.8824 | 6.1160 | -1.9942 | 0.6606 |
| Tb927.8.4050 | 51.3398 | 53.4834 | 38.5172 | 53.1443 | 44.1640 | 0.0000 | -0.5729 | 0.1108 |
| Tb927.6.2340 | 51.3398 | 10.6967 | 37.1416 | 0.0000 | 9.6009 | 0.0000 | -3.5368 | 1.0861 |
| Tb927.10.10180 | 51.3398 | 12.5843 | 31.6391 | 0.0000 | 0.0000 | 0.0000 | -7.1387 | 3.2979 |
| Tb927.11.180 | 51.3398 | 28.3147 | 57.7758 | 0.0000 | 0.0000 | 0.0000 | -7.6596 | 4.6289 |
| Tb927.10.14210 | 50.7497 | 42.1575 | 67.4051 | 43.0216 | 0.0000 | 0.0000 | -1.8935 | 0.4523 |
| Tb927.11.17020 | 50.7497 | 37.7530 | 34.3903 | 0.0000 | 0.0000 | 0.0000 | -7.5032 | 4.3347 |
| Tb927.6.3970 | 50.7497 | 74.8767 | 48.1465 | 0.0000 | 1.9202 | 0.0000 | -7.0296 | 4.5399 |
| Tb927.11.2770 | 50.1595 | 33.9777 | 85.2880 | 10.1227 | 7.6807 | 0.0000 | -3.3145 | 1.8280 |
| Tb927.11.2770 | 50.1595 | 33.9777 | 85.2880 | 10.1227 | 7.6807 | 0.0000 | -3.3145 | 1.8280 |
| Tb927.7.3660 | 50.1595 | 26.4271 | 50.8977 | 0.0000 | 0.0000 | 0.0000 | -7.5520 | 4.3767 |
| Tb927.3.4350 | 50.1595 | 50.9665 | 55.0245 | 0.0000 | 0.0000 | 0.0000 | -7.8460 | 5.2003 |
| Tb927.4.1930 | 49.5694 | 35.8653 | 9.6293 | 0.0000 | 0.0000 | 0.7645 | -6.1987 | 2.6217 |
| Tb927.11.1430 | 49.5694 | 23.9102 | 24.7610 | 0.0000 | 0.0000 | 0.0000 | -7.1812 | 3.5317 |
| Tb927.7.6220 | 49.5694 | 33.3485 | 19.2586 | 0.0000 | 0.0000 | 0.0000 | -7.2399 | 3.6267 |
| Tb927.6.3680 | 49.5694 | 62.9216 | 22.0098 | 0.0000 | 0.0000 | 0.7645 | -6.6936 | 3.6656 |
| Tb927.9.12790 | 49.5694 | 27.6855 | 37.1416 | 0.0000 | 0.0000 | 0.0000 | -7.3983 | 4.0661 |
| Tb927.11.16210 | 48.9793 | 36.4945 | 6.8781 | 39.2255 | 21.1219 | 0.0000 | -0.6321 | 0.1020 |

| | | | | | | | | |
|---|---|---|---|---|---|---|---|---|
| Tb927.11.16210 | 48.9793 | 36.4945 | 6.8781 | 39.2255 | 21.1219 | 0.0000 | -0.6321 | 0.1020 |
| Tb927.9.12330 | 48.9793 | 56.0002 | 20.6342 | 12.6534 | 0.0000 | 0.0000 | -3.3114 | 1.1553 |
| Tb927.9.12330 | 48.9793 | 56.0002 | 20.6342 | 12.6534 | 0.0000 | 0.0000 | -3.3114 | 1.1553 |
| Tb927.10.12600 | 48.9793 | 23.2810 | 19.2586 | 2.5307 | 0.0000 | 0.0000 | -5.1977 | 2.1395 |
| Tb927.10.1530 | 48.9793 | 28.3147 | 38.5172 | 0.0000 | 3.8403 | 2.2935 | -4.3121 | 2.5424 |
| Tb927.11.5830 | 48.9793 | 48.4496 | 50.8977 | 0.0000 | 0.0000 | 0.0000 | -7.7722 | 5.0317 |
| Tb927.4.2320 | 48.3892 | 38.3822 | 8.2537 | 27.8375 | 0.0000 | 0.7645 | -1.7333 | 0.3719 |
| Tb927.4.2320 | 48.3892 | 38.3822 | 8.2537 | 27.8375 | 0.0000 | 0.7645 | -1.7333 | 0.3719 |
| Tb927.4.5090 | 48.3892 | 31.4608 | 46.7709 | 0.0000 | 0.0000 | 23.6994 | -2.3471 | 0.6561 |
| Tb927.11.15520 | 48.3892 | 11.9551 | 41.2684 | 0.0000 | 0.0000 | 3.8225 | -4.4632 | 1.8742 |
| Tb927.3.4120 | 48.3892 | 82.4273 | 56.4002 | 11.3881 | 0.0000 | 0.7645 | -3.9345 | 2.5617 |
| Tb927.3.4120 | 48.3892 | 82.4273 | 56.4002 | 11.3881 | 0.0000 | 0.7645 | -3.9345 | 2.5617 |
| Tb927.10.13860 | 48.3892 | 24.5394 | 49.5221 | 0.0000 | 0.0000 | 1.5290 | -5.8551 | 3.0833 |
| Tb927.7.5450 | 48.3892 | 50.9665 | 44.0196 | 0.0000 | 0.0000 | 0.0000 | -7.7245 | 4.8897 |
| Tb927.8.4100 | 47.7991 | 56.6295 | 44.0196 | 55.6750 | 44.1640 | 0.0000 | -0.5850 | 0.1148 |
| Tb927.11.14410 | 47.7991 | 45.3036 | 11.0049 | 31.6335 | 0.0000 | 0.0000 | -1.7199 | 0.3309 |
| Tb927.11.14410 | 47.7991 | 45.3036 | 11.0049 | 31.6335 | 0.0000 | 0.0000 | -1.7199 | 0.3309 |
| Tb927.10.9140 | 47.7991 | 30.2024 | 60.5270 | 1.2653 | 0.0000 | 48.1633 | -1.4457 | 0.3387 |
| Tb927.3.5280 | 47.7991 | 69.2138 | 52.2733 | 0.0000 | 0.0000 | 0.0000 | -7.9640 | 5.4556 |
| Tb927.9.10060 | 47.2090 | 91.2364 | 16.5074 | 1.2653 | 0.0000 | 140.6675 | -0.1229 | 0.0099 |
| Tb927.8.1790 | 47.2090 | 52.2249 | 28.8879 | 0.0000 | 42.2438 | 19.8769 | -1.0680 | 0.2631 |
| Tb927.10.11770 | 47.2090 | 56.0002 | 27.5123 | 15.1841 | 0.0000 | 0.0000 | -3.1043 | 1.0545 |
| Tb927.10.11770 | 47.2090 | 56.0002 | 27.5123 | 15.1841 | 0.0000 | 0.0000 | -3.1043 | 1.0545 |
| Tb927.7.5270 | 47.2090 | 72.3599 | 9.6293 | 0.0000 | 13.4412 | 0.7645 | -3.3187 | 1.2069 |
| Tb927.9.15930 | 47.2090 | 30.8316 | 28.8879 | 0.0000 | 0.0000 | 0.0000 | -7.3028 | 3.8563 |
| Tb927.11.11980 | 46.6189 | 50.9665 | 42.6440 | 0.0000 | 3.8403 | 3.0580 | -4.3736 | 3.1177 |
| Tb927.1.1210 | 46.6189 | 35.8653 | 53.6489 | 2.5307 | 0.0000 | 0.7645 | -5.2990 | 3.4766 |
| Tb927.9.11070 | 46.6189 | 23.9102 | 34.3903 | 0.0000 | 0.0000 | 0.0000 | -7.2735 | 3.7675 |
| Tb927.11.10070 | 46.6189 | 44.0451 | 20.6342 | 0.0000 | 0.0000 | 0.0000 | -7.3632 | 3.9155 |
| Tb927.9.5240 | 46.6189 | 90.6071 | 35.7660 | 3.7960 | 0.0000 | 1.5290 | -4.9404 | 3.9155 |
| Tb927.4.3820 | 46.6189 | 56.6295 | 19.2586 | 0.0000 | 0.0000 | 0.0000 | -7.5023 | 4.1291 |
| Tb927.9.12030 | 46.6189 | 91.2364 | 30.2635 | 0.0000 | 0.0000 | 0.7645 | -7.0130 | 4.2711 |
| Tb927.3.2210 | 46.6189 | 33.9777 | 81.1612 | 0.0000 | 0.0000 | 0.0000 | -7.8921 | 5.1195 |
| Tb927.11.15730 | 46.0288 | 0.6292 | 33.0147 | 2.5307 | 0.0000 | 0.0000 | -4.9649 | 1.3669 |
| Tb927.9.3290 | 46.0288 | 5.0337 | 23.3854 | 0.0000 | 0.0000 | 0.7645 | -5.8422 | 2.0090 |
| Tb927.3.945 | 46.0288 | 60.4048 | 45.3952 | 0.0000 | 0.0000 | 0.0000 | -7.8074 | 5.0800 |
| Tb927.11.13790 | 45.4386 | 5.0337 | 2.7512 | 54.4096 | 0.0000 | 43.5763 | 0.8759 | 0.1462 |
| Tb927.11.7940 | 45.4386 | 39.0114 | 17.8830 | 0.0000 | 1.9202 | 3.0580 | -4.2908 | 2.1687 |
| Tb927.5.3140 | 45.4386 | 50.3373 | 17.8830 | 0.0000 | 0.0000 | 0.0000 | -7.3942 | 3.9155 |
| Tb927.11.3880 | 44.8485 | 73.6183 | 35.7660 | 0.0000 | 11.5210 | 23.6994 | -2.1073 | 0.8203 |
| Tb927.7.1640 | 44.8485 | 2.5169 | 8.2537 | 0.0000 | 0.0000 | 0.0000 | -6.3629 | 1.7291 |
| Tb927.4.1580 | 44.8485 | 37.7530 | 1.3756 | 0.0000 | 0.0000 | 0.0000 | -6.9592 | 2.4365 |
| Tb927.8.5520 | 44.8485 | 28.9439 | 74.2831 | 0.0000 | 0.0000 | 1.5290 | -6.1160 | 3.5938 |
| Tb927.10.1440 | 44.8485 | 45.9328 | 48.1465 | 0.0000 | 0.0000 | 0.0000 | -7.6776 | 4.7938 |
| Tb927.11.16440 | 44.2584 | 33.9777 | 8.2537 | 11.3881 | 5.7605 | 0.0000 | -2.3757 | 0.6638 |
| Tb927.11.16440 | 44.2584 | 33.9777 | 8.2537 | 11.3881 | 5.7605 | 0.0000 | -2.3757 | 0.6638 |
| Tb927.10.3050 | 44.2584 | 10.0675 | 31.6391 | 11.3881 | 0.0000 | 0.0000 | -2.9115 | 0.7546 |
| Tb927.10.3050 | 44.2584 | 10.0675 | 31.6391 | 11.3881 | 0.0000 | 0.0000 | -2.9115 | 0.7546 |
| Tb927.10.14130 | 44.2584 | 6.9214 | 9.6293 | 0.0000 | 1.9202 | 0.0000 | -5.4961 | 1.6218 |
| Tb927.9.2110 | 44.2584 | 25.7979 | 22.0098 | 0.0000 | 0.0000 | 3.8225 | -4.3235 | 1.7885 |
| Tb927.11.9500 | 44.2584 | 0.6292 | 49.5221 | 0.0000 | 0.0000 | 0.0000 | -7.1172 | 2.4768 |
| Tb927.11.5990 | 44.2584 | 42.7867 | 17.8830 | 0.0000 | 1.9202 | 0.0000 | -6.2968 | 2.9584 |
| Tb927.11.16450 | 44.2584 | 22.6518 | 24.7610 | 0.0000 | 0.0000 | 0.0000 | -7.0807 | 3.3455 |
| Tb927.4.5000 | 44.2584 | 22.0226 | 27.5123 | 0.0000 | 0.0000 | 0.0000 | -7.1130 | 3.4194 |
| Tb927.7.430 | 44.2584 | 45.9328 | 44.0196 | 1.2653 | 0.0000 | 2.2935 | -4.9993 | 3.4249 |
| Tb927.4.2960 | 44.2584 | 33.9777 | 24.7610 | 0.0000 | 0.0000 | 0.0000 | -7.2498 | 3.7381 |
| Tb927.11.240 | 43.6683 | 6.9214 | 24.7610 | 0.0000 | 11.5210 | 0.0000 | -2.8281 | 0.6421 |
| Tb927.8.5800 | 43.6683 | 8.1798 | 2.7512 | 0.0000 | 0.0000 | 0.7645 | -5.4067 | 1.4115 |
| Tb927.6.4080 | 43.6683 | 33.3485 | 11.0049 | 0.0000 | 0.0000 | 2.2935 | -4.9399 | 1.9307 |
| Tb927.4.4990 | 43.6683 | 10.0675 | 33.0147 | 1.2653 | 0.0000 | 0.0000 | -6.0106 | 2.4260 |
| Tb927.11.13710 | 43.6683 | 32.0900 | 23.3854 | 0.0000 | 0.0000 | 0.0000 | -7.1949 | 3.6099 |
| Tb927.11.9870 | 43.6683 | 79.9105 | 27.5123 | 0.0000 | 0.0000 | 0.7645 | -6.8597 | 3.9851 |
| Tb927.10.7450 | 43.6683 | 58.5171 | 34.3903 | 0.0000 | 0.0000 | 0.0000 | -7.6563 | 4.6711 |
| Tb927.8.2530 | 43.0782 | 33.3485 | 35.7660 | 50.6136 | 38.4034 | 0.0000 | -0.3461 | 0.0573 |
| Tb927.6.1820 | 43.0782 | 13.2135 | 4.1268 | 0.0000 | 0.0000 | 0.0000 | -6.4848 | 1.9898 |

| | | | | | | | | |
|---|---|---|---|---|---|---|---|---|
| Tb927.10.15180 | 43.0782 | 37.7530 | 5.5025 | 0.0000 | 0.0000 | 0.0000 | -6.9994 | 2.8215 |
| Tb927.6.830 | 43.0782 | 71.7306 | 55.0245 | 0.0000 | 5.7605 | 0.0000 | -5.2812 | 3.4194 |
| Tb927.11.1230 | 43.0782 | 50.3373 | 66.0294 | 0.0000 | 3.8403 | 0.0000 | -5.8910 | 3.6579 |
| Tb927.4.390 | 42.4881 | 31.4608 | 44.0196 | 59.4710 | 15.3614 | 0.0000 | -0.6606 | 0.1205 |
| Tb927.10.2600 | 42.4881 | 14.4720 | 13.7561 | 1.2653 | 0.0000 | 0.0000 | -5.7192 | 2.0390 |
| Tb927.7.2130 | 42.4881 | 29.5732 | 30.2635 | 3.7960 | 1.9202 | 0.0000 | -4.2779 | 2.1183 |
| Tb927.7.7030 | 42.4881 | 18.2473 | 34.3903 | 0.0000 | 1.9202 | 0.7645 | -5.3355 | 2.4964 |
| Tb927.6.3450 | 42.4881 | 76.1352 | 30.2635 | 1.2653 | 0.0000 | 0.0000 | -6.8059 | 3.9724 |
| Tb927.10.2190 | 42.4881 | 40.2698 | 83.9124 | 0.0000 | 0.0000 | 0.0000 | -7.9351 | 5.2395 |
| Tb927.11.6650 | 41.8980 | 34.6069 | 53.6489 | 0.0000 | 32.6429 | 0.7645 | -2.0210 | 0.5359 |
| Tb927.11.8130 | 41.8980 | 26.4271 | 30.2635 | 7.5920 | 0.0000 | 0.0000 | -3.7002 | 1.3548 |
| Tb927.11.1190 | 41.8980 | 32.7192 | 8.2537 | 3.7960 | 1.9202 | 0.0000 | -3.9566 | 1.4583 |
| Tb927.11.2570 | 41.8980 | 32.0900 | 45.3952 | 2.5307 | 0.0000 | 1.5290 | -4.7527 | 2.9811 |
| Tb927.7.410 | 41.8980 | 48.4496 | 50.8977 | 1.2653 | 0.0000 | 0.7645 | -5.9480 | 3.7675 |
| Tb927.5.4340 | 41.3079 | 36.4945 | 17.8830 | 12.6534 | 0.0000 | 0.0000 | -2.9184 | 0.8249 |
| Tb927.5.4340 | 41.3079 | 36.4945 | 17.8830 | 12.6534 | 0.0000 | 0.0000 | -2.9184 | 0.8249 |
| Tb927.9.6430 | 41.3079 | 21.3934 | 15.1317 | 0.0000 | 3.8403 | 4.5870 | -3.1951 | 1.1616 |
| Tb927.6.4610 | 41.3079 | 12.5843 | 2.7512 | 1.2653 | 0.0000 | 0.7645 | -4.6544 | 1.3020 |
| Tb927.10.9970 | 41.3079 | 27.6855 | 17.8830 | 3.7960 | 1.9202 | 0.0000 | -4.0322 | 1.6741 |
| Tb927.11.3170 | 41.3079 | 22.0226 | 8.2537 | 0.0000 | 0.0000 | 0.7645 | -5.7919 | 2.0509 |
| Tb927.11.5200 | 41.3079 | 35.2361 | 34.3903 | 0.0000 | 0.0000 | 0.7645 | -6.4113 | 3.2963 |
| Tb927.5.650 | 41.3079 | 64.1801 | 6.8781 | 0.0000 | 0.0000 | 0.0000 | -7.3790 | 3.4825 |
| Tb927.8.3870 | 41.3079 | 29.5732 | 31.6391 | 0.0000 | 0.0000 | 0.0000 | -7.2407 | 3.7552 |
| Tb927.11.12310 | 40.7177 | 25.1686 | 1.3756 | 0.0000 | 11.5210 | 0.0000 | -2.6503 | 0.4972 |
| Tb927.8.560 | 40.7177 | 37.7530 | 31.6391 | 2.5307 | 0.0000 | 0.7645 | -4.9984 | 2.8042 |
| Tb927.7.480 | 40.7177 | 53.4834 | 38.5172 | 0.0000 | 0.0000 | 0.0000 | -7.6136 | 4.6077 |
| Tb927.10.4390 | 40.1276 | 115.1466 | 61.9026 | 3.7960 | 67.2060 | 0.0000 | -1.6466 | 0.4407 |
| Tb927.3.2710 | 40.1276 | 5.0337 | 4.1268 | 0.0000 | 1.9202 | 0.0000 | -5.1890 | 1.2582 |
| Tb927.3.1450 | 40.1276 | 22.0226 | 41.2684 | 2.5307 | 0.0000 | 8.4095 | -3.1038 | 1.3745 |
| Tb927.3.3150 | 40.1276 | 52.2249 | 17.8830 | 0.0000 | 1.9202 | 0.0000 | -6.3685 | 3.0608 |
| Tb927.5.3710 | 40.1276 | 69.2138 | 35.7660 | 0.0000 | 0.0000 | 0.0000 | -7.7437 | 4.8176 |
| Tb927.8.5780 | 40.1276 | 44.6744 | 94.9173 | 0.0000 | 0.0000 | 0.0000 | -8.0432 | 5.4556 |
| Tb927.11.16510 | 39.5375 | 1.2584 | 33.0147 | 0.0000 | 0.0000 | 0.0000 | -6.7633 | 2.1769 |
| Tb927.7.3580 | 39.5375 | 51.5957 | 28.8879 | 0.0000 | 0.0000 | 3.8225 | -4.6736 | 2.4748 |
| Tb927.10.12210 | 39.5375 | 58.5171 | 44.0196 | 0.0000 | 0.0000 | 1.5290 | -6.0588 | 3.6148 |
| Tb927.7.390 | 39.5375 | 50.3373 | 48.1465 | 1.2653 | 0.0000 | 0.0000 | -6.6922 | 3.9048 |
| Tb927.3.1400 | 39.5375 | 56.0002 | 78.4100 | 0.0000 | 0.0000 | 1.5290 | -6.3355 | 4.1818 |
| Tb927.8.2190 | 39.5375 | 39.6406 | 67.4051 | 0.0000 | 0.0000 | 0.0000 | -7.7511 | 4.8822 |
| Tb927.4.2000 | 38.9474 | 74.8767 | 56.4002 | 44.2869 | 0.0000 | 0.0000 | -1.9396 | 0.4741 |
| Tb927.11.5300 | 38.9474 | 47.1912 | 13.7561 | 0.0000 | 5.7605 | 0.0000 | -4.4081 | 1.6885 |
| Tb927.7.7010 | 38.9474 | 50.3373 | 13.7561 | 0.0000 | 0.0000 | 0.0000 | -7.2532 | 3.5456 |
| Tb927.11.7490 | 38.3573 | 65.4385 | 53.6489 | 56.9403 | 67.2060 | 0.0000 | -0.3548 | 0.0627 |
| Tb927.7.2590 | 38.3573 | 47.8204 | 34.3903 | 0.0000 | 9.6009 | 64.9822 | -0.6716 | 0.1265 |
| Tb927.7.930 | 38.3573 | 29.5732 | 27.5123 | 0.0000 | 28.8026 | 0.0000 | -1.7841 | 0.3490 |
| Tb927.9.11690 | 38.3573 | 46.5620 | 20.6342 | 0.0000 | 0.0000 | 0.0000 | -7.2864 | 3.7570 |
| Tb927.2.4280 | 37.7672 | 4.4045 | 34.3903 | 0.0000 | 19.2017 | 0.0000 | -2.0608 | 0.3763 |
| Tb927.7.890 | 37.7672 | 34.6069 | 35.7660 | 18.9801 | 0.0000 | 9.9385 | -1.8682 | 0.6580 |
| Tb927.7.890 | 37.7672 | 34.6069 | 35.7660 | 18.9801 | 0.0000 | 9.9385 | -1.8682 | 0.6580 |
| Tb927.11.7430 | 37.7672 | 1.8876 | 38.5172 | 8.8574 | 0.0000 | 0.0000 | -3.1344 | 0.7170 |
| Tb927.11.3130 | 37.7672 | 6.2922 | 22.0098 | 0.0000 | 0.0000 | 6.8805 | -3.1189 | 0.7728 |
| Tb927.8.4660 | 37.7672 | 6.2922 | 35.7660 | 1.2653 | 0.0000 | 1.5290 | -4.6591 | 1.7929 |
| Tb927.10.2390 | 37.7672 | 25.1686 | 4.1268 | 0.0000 | 0.0000 | 0.7645 | -5.7003 | 1.8339 |
| Tb927.5.3220 | 37.7672 | 13.8428 | 41.2684 | 1.2653 | 0.0000 | 0.0000 | -6.1089 | 2.6437 |
| Tb927.11.3090 | 37.7672 | 47.8204 | 66.0294 | 0.0000 | 0.0000 | 4.5870 | -4.7441 | 3.0057 |
| Tb927.11.12300 | 37.7672 | 35.2361 | 38.5172 | 0.0000 | 0.0000 | 0.0000 | -7.3607 | 4.0450 |
| Tb927.11.12080 | 37.1771 | 1.2584 | 9.6293 | 0.0000 | 9.6009 | 9.9385 | -1.3051 | 0.2009 |
| Tb927.5.288b | 37.1771 | 33.9777 | 35.7660 | 8.8574 | 0.0000 | 9.1740 | -2.4948 | 1.0871 |
| Tb927.9.7260 | 37.1771 | 0.6292 | 11.0049 | 0.0000 | 0.0000 | 0.7645 | -5.2413 | 1.1757 |
| Tb927.5.4050 | 37.1771 | 33.9777 | 13.7561 | 0.0000 | 0.0000 | 3.0580 | -4.5105 | 1.7509 |
| Tb927.9.3640 | 37.1771 | 37.7530 | 37.1416 | 1.2653 | 0.0000 | 0.0000 | -6.3893 | 3.3059 |
| Tb927.6.4930 | 37.1771 | 77.3936 | 44.0196 | 2.5307 | 0.0000 | 2.2935 | -4.8804 | 3.7698 |
| Tb927.10.9400 | 37.1771 | 35.2361 | 79.7856 | 1.2653 | 0.0000 | 0.0000 | -6.8268 | 4.0232 |
| Tb927.11.5290 | 36.5870 | 52.8542 | 23.3854 | 0.0000 | 15.3614 | 0.0000 | -2.9953 | 0.8873 |
| Tb927.8.5670 | 36.5870 | 35.8653 | 8.2537 | 0.0000 | 0.0000 | 0.7645 | -5.9639 | 2.2812 |
| Tb927.11.310 | 36.5870 | 31.4608 | 50.8977 | 3.7960 | 0.0000 | 0.0000 | -4.9954 | 2.5835 |
| Tb927.5.2325 | 36.5870 | 10.6967 | 53.6489 | 0.0000 | 1.9202 | 0.0000 | -6.2256 | 2.6939 |
| Tb927.10.2700 | 36.5870 | 2.5169 | 68.7807 | 0.0000 | 0.0000 | 0.0000 | -7.3067 | 3.0150 |
| Tb927.10.6430 | 35.9968 | 3.7753 | 24.7610 | 106.2886 | 0.0000 | 0.0000 | 0.7219 | 0.0922 |
| Tb927.10.4380 | 35.9968 | 40.2698 | 6.8781 | 7.5920 | 1.9202 | 0.0000 | -3.1665 | 0.9792 |
| Tb927.10.10130 | 35.9968 | 11.3259 | 11.0049 | 0.0000 | 0.0000 | 1.5290 | -4.8526 | 1.4169 |

| | | | | | | | | |
|---|---|---|---|---|---|---|---|---|
| Tb927.7.7560 | 35.9968 | 20.7641 | 8.2537 | 1.2653 | 1.9202 | 0.0000 | -4.5948 | 1.5113 |
| Tb927.10.4000 | 35.9968 | 11.3259 | 4.1268 | 0.0000 | 0.0000 | 0.0000 | -6.2530 | 1.7278 |
| Tb927.3.5010 | 35.9968 | 15.7304 | 4.1268 | 0.0000 | 0.0000 | 0.0000 | -6.3716 | 1.8892 |
| Tb927.4.2850 | 35.9968 | 37.7530 | 34.3903 | 1.2653 | 0.0000 | 0.0000 | -6.3377 | 3.2044 |
| Tb927.10.7985 | 35.9968 | 24.5394 | 37.1416 | 0.0000 | 0.0000 | 0.0000 | -7.1683 | 3.5918 |
| Tb927.11.7500 | 35.4067 | 87.4611 | 60.5270 | 54.4096 | 61.4455 | 0.0000 | -0.6756 | 0.1421 |
| Tb927.4.1760 | 35.4067 | 3.7753 | 11.0049 | 0.0000 | 0.0000 | 9.9385 | -2.2499 | 0.3899 |
| Tb927.9.13100 | 35.4067 | 14.4720 | 9.6293 | 11.3881 | 0.0000 | 0.0000 | -2.3865 | 0.4697 |
| Tb927.9.13100 | 35.4067 | 14.4720 | 9.6293 | 11.3881 | 0.0000 | 0.0000 | -2.3865 | 0.4697 |
| Tb927.6.2590 | 35.4067 | 5.6629 | 55.0245 | 2.5307 | 9.6009 | 0.0000 | -3.0968 | 0.9786 |
| Tb927.6.4020 | 35.4067 | 62.9216 | 56.4002 | 20.2454 | 0.0000 | 1.5290 | -2.8165 | 1.2031 |
| Tb927.6.4020 | 35.4067 | 62.9216 | 56.4002 | 20.2454 | 0.0000 | 1.5290 | -2.8165 | 1.2031 |
| Tb927.11.2980 | 35.4067 | 25.7979 | 46.7709 | 0.0000 | 0.0000 | 1.5290 | -5.6791 | 2.7696 |
| Tb927.10.6980 | 35.4067 | 22.0226 | 38.5172 | 0.0000 | 0.0000 | 0.7645 | -6.1999 | 2.8553 |
| Tb927.10.8820 | 35.4067 | 49.0789 | 31.6391 | 0.0000 | 1.9202 | 0.7645 | -5.6319 | 3.0963 |
| Tb927.7.3360 | 35.4067 | 41.5283 | 15.1317 | 0.0000 | 0.0000 | 0.0000 | -7.0901 | 3.2979 |
| Tb927.8.1665 | 35.4067 | 52.2249 | 26.1367 | 0.0000 | 0.0000 | 0.7645 | -6.4507 | 3.2979 |
| Tb927.11.2550 | 34.8166 | 35.2361 | 5.5025 | 0.0000 | 9.6009 | 0.0000 | -3.1236 | 0.7527 |
| Tb927.10.13910 | 34.8166 | 0.6292 | 12.3805 | 0.0000 | 0.0000 | 0.0000 | -6.1420 | 1.4169 |
| Tb927.7.6610 | 34.8166 | 12.5843 | 28.8879 | 0.0000 | 0.0000 | 0.7645 | -5.8728 | 2.2581 |
| Tb927.6.3710 | 34.8166 | 31.4608 | 17.8830 | 0.0000 | 0.0000 | 0.0000 | -6.9593 | 3.1032 |
| Tb927.11.12150 | 34.8166 | 106.3375 | 56.4002 | 2.5307 | 1.9202 | 0.0000 | -5.6870 | 4.3434 |
| Tb927.11.15360 | 34.2265 | 16.3596 | 4.1268 | 0.0000 | 0.0000 | 5.3515 | -3.2051 | 0.7119 |
| Tb927.9.10970 | 34.2265 | 0.6292 | 12.3805 | 0.0000 | 3.8403 | 0.7645 | -3.4999 | 0.7255 |
| Tb927.3.2880 | 34.2265 | 9.4382 | 5.5025 | 0.0000 | 0.0000 | 0.7645 | -5.2541 | 1.3835 |
| Tb927.11.16750 | 33.6364 | 17.6181 | 9.6293 | 40.4909 | 0.0000 | 9.1740 | -0.2925 | 0.0419 |
| Tb927.11.16750 | 33.6364 | 17.6181 | 9.6293 | 40.4909 | 0.0000 | 9.1740 | -0.2925 | 0.0419 |
| Tb927.6.2280 | 33.6364 | 14.4720 | 33.0147 | 0.0000 | 17.2815 | 0.7645 | -2.2578 | 0.5621 |
| Tb927.11.8900 | 33.6364 | 95.0116 | 17.8830 | 0.0000 | 17.2815 | 0.0000 | -3.1936 | 1.0117 |
| Tb927.3.5690 | 33.6364 | 42.1575 | 9.6293 | 0.0000 | 0.0000 | 6.1160 | -3.6284 | 1.1690 |
| Tb927.10.3470 | 33.6364 | 25.7979 | 13.7561 | 0.0000 | 0.0000 | 0.0000 | -6.7586 | 2.6901 |
| Tb927.11.5890 | 33.6364 | 21.3934 | 19.2586 | 0.0000 | 0.0000 | 0.0000 | -6.7778 | 2.7673 |
| Tb927.3.3599 | 33.0463 | 16.9888 | 8.2537 | 0.0000 | 0.0000 | 12.9964 | -2.0891 | 0.3917 |
| Tb927.5.3270 | 33.0463 | 15.7304 | 8.2537 | 0.0000 | 7.6807 | 0.0000 | -3.0575 | 0.6656 |
| Tb927.7.3950 | 33.0463 | 11.3259 | 8.2537 | 1.2653 | 0.0000 | 2.2935 | -3.7321 | 1.0669 |
| Tb927.9.14430 | 33.0463 | 0.6292 | 30.2635 | 2.5307 | 0.0000 | 0.0000 | -4.6419 | 1.1197 |
| Tb927.11.7790 | 33.0463 | 8.1798 | 2.7512 | 0.0000 | 0.0000 | 0.0000 | -6.0271 | 1.4393 |
| Tb927.10.9850 | 33.0463 | 6.9214 | 13.7561 | 0.0000 | 0.0000 | 0.0000 | -6.3103 | 1.8953 |
| Tb927.10.750 | 33.0463 | 34.6069 | 11.0049 | 0.0000 | 0.0000 | 0.0000 | -6.8638 | 2.8126 |
| Tb927.6.3640 | 33.0463 | 34.6069 | 28.8879 | 1.2653 | 0.0000 | 0.0000 | -6.1728 | 2.8901 |
| Tb927.9.720 | 33.0463 | 11.9551 | 53.6489 | 0.0000 | 0.0000 | 0.0000 | -7.1778 | 3.3553 |
| Tb927.3.1955 | 33.0463 | 22.6518 | 41.2684 | 0.0000 | 0.0000 | 0.0000 | -7.1562 | 3.5445 |
| Tb927.11.2080 | 33.0463 | 20.7641 | 53.6489 | 0.0000 | 0.0000 | 0.0000 | -7.3021 | 3.7675 |
| Tb927.6.2520 | 33.0463 | 69.8430 | 19.2586 | 0.0000 | 0.0000 | 0.0000 | -7.4976 | 4.0450 |
| Tb927.10.5550 | 33.0463 | 32.0900 | 59.1514 | 0.0000 | 0.0000 | 0.0000 | -7.5125 | 4.3008 |
| Tb927.10.11060 | 33.0463 | 22.6518 | 94.9173 | 0.0000 | 0.0000 | 0.0000 | -7.7862 | 4.5709 |
| Tb927.4.3930 | 32.4562 | 15.1012 | 28.8879 | 0.0000 | 0.0000 | 10.7030 | -2.7200 | 0.6988 |
| Tb927.9.8290 | 32.4562 | 5.0337 | 24.7610 | 0.0000 | 5.7605 | 0.0000 | -3.6435 | 0.9013 |
| Tb927.8.3320 | 32.4562 | 14.4720 | 42.6440 | 5.0614 | 7.6807 | 0.0000 | -2.9050 | 1.0067 |
| Tb927.10.8800 | 32.4562 | 29.5732 | 37.1416 | 0.0000 | 0.0000 | 0.7645 | -6.2479 | 2.9779 |
| Tb927.9.2390 | 31.8661 | 66.0677 | 4.1268 | 22.7761 | 0.0000 | 0.0000 | -2.1654 | 0.4394 |
| Tb927.9.2390 | 31.8661 | 66.0677 | 4.1268 | 22.7761 | 0.0000 | 0.0000 | -2.1654 | 0.4394 |
| Tb927.11.6520 | 31.8661 | 23.2810 | 24.7610 | 10.1227 | 0.0000 | 0.0000 | -2.9779 | 0.8149 |
| Tb927.4.3480 | 31.8661 | 11.9551 | 2.7512 | 1.2653 | 0.0000 | 0.7645 | -4.3738 | 1.0921 |
| Tb927.5.1630 | 31.8661 | 16.9888 | 1.3756 | 1.2653 | 0.0000 | 0.7645 | -4.4832 | 1.1260 |
| Tb927.9.11150 | 31.8661 | 15.1012 | 23.3854 | 0.0000 | 1.9202 | 0.0000 | -5.7078 | 2.0875 |
| Tb927.8.5680 | 31.8661 | 39.6406 | 27.5123 | 1.2653 | 0.0000 | 0.0000 | -6.2104 | 2.9406 |
| Tb927.10.14680 | 31.8661 | 40.2698 | 30.2635 | 0.0000 | 0.0000 | 0.0000 | -7.2393 | 3.7564 |
| Tb927.9.1700 | 31.2759 | 16.3596 | 6.8781 | 0.0000 | 5.7605 | 0.0000 | -3.4518 | 0.7895 |
| Tb927.8.2150 | 31.2759 | 18.2473 | 44.0196 | 3.7960 | 0.0000 | 0.0000 | -4.6378 | 1.9004 |
| Tb927.6.2460 | 31.2759 | 27.0563 | 19.2586 | 1.2653 | 0.0000 | 0.7645 | -5.0946 | 2.1305 |
| Tb927.7.5810 | 31.2759 | 13.2135 | 15.1317 | 0.0000 | 0.0000 | 0.0000 | -6.4607 | 2.1955 |
| Tb927.10.2500 | 31.2759 | 32.0900 | 38.5172 | 0.0000 | 0.0000 | 0.0000 | -7.2291 | 3.7494 |
| Tb927.8.1100 | 30.6858 | 61.0340 | 22.0098 | 0.0000 | 0.0000 | 13.7609 | -2.9412 | 0.9395 |
| Tb927.11.16960 | 30.6858 | 27.0563 | 2.7512 | 2.5307 | 1.9202 | 0.0000 | -3.8877 | 1.0808 |
| Tb927.11.990 | 30.6858 | 13.2135 | 4.1268 | 1.2653 | 0.0000 | 0.0000 | -5.1552 | 1.3319 |
| Tb927.11.1580 | 30.0957 | 28.9439 | 45.3952 | 39.2255 | 0.0000 | 19.1124 | -0.8188 | 0.1832 |
| Tb927.11.1580 | 30.0957 | 28.9439 | 45.3952 | 39.2255 | 0.0000 | 19.1124 | -0.8188 | 0.1832 |
| Tb927.2.2340 | 30.0957 | 16.9888 | 20.6342 | 5.0614 | 0.0000 | 9.9385 | -2.0959 | 0.6009 |
| Tb927.10.5120 | 30.0957 | 47.8204 | 90.7905 | 0.0000 | 0.0000 | 20.6414 | -2.9394 | 1.0648 |

| | | | | | | | | |
|---|---|---|---|---|---|---|---|---|
| Tb927.11.13390 | 30.0957 | 6.9214 | 28.8879 | 0.0000 | 0.0000 | 0.0000 | -6.5991 | 2.3179 |
| Tb927.11.9970 | 30.0957 | 54.1126 | 61.9026 | 0.0000 | 0.0000 | 4.5870 | -4.6987 | 2.8303 |
| Tb927.10.12100 | 30.0957 | 42.1575 | 23.3854 | 0.0000 | 0.0000 | 0.0000 | -7.1425 | 3.5089 |
| Tb927.9.7250 | 30.0957 | 36.4945 | 50.8977 | 0.0000 | 0.0000 | 0.0000 | -7.4327 | 4.1530 |
| Tb927.4.5440 | 30.0957 | 49.0789 | 45.3952 | 0.0000 | 0.0000 | 0.0000 | -7.5195 | 4.3522 |
| Tb927.7.6370 | 29.5056 | 13.2135 | 41.2684 | 0.0000 | 21.1219 | 23.6994 | -0.8989 | 0.1785 |
| Tb927.2.5240 | 29.5056 | 2.5169 | 41.2684 | 0.0000 | 5.7605 | 0.7645 | -3.6443 | 1.0466 |
| Tb927.9.9750 | 29.5056 | 7.5506 | 4.1268 | 0.0000 | 0.0000 | 0.7645 | -5.0007 | 1.1421 |
| Tb927.7.2210 | 29.5056 | 7.5506 | 12.3805 | 0.0000 | 0.0000 | 0.0000 | -6.1906 | 1.7660 |
| Tb927.11.2790 | 29.5056 | 34.6069 | 5.5025 | 0.0000 | 0.0000 | 0.0000 | -6.6889 | 2.3841 |
| Tb927.3.3530 | 29.5056 | 40.8991 | 6.8781 | 0.0000 | 0.0000 | 0.0000 | -6.8393 | 2.6403 |
| Tb927.6.3250 | 29.5056 | 64.1801 | 24.7610 | 0.0000 | 0.0000 | 0.7645 | -6.5095 | 3.3127 |
| Tb927.4.1440 | 28.9155 | 25.7979 | 9.6293 | 0.0000 | 21.1219 | 3.0580 | -1.4759 | 0.2957 |
| Tb927.4.1670 | 28.9155 | 72.3599 | 56.4002 | 24.0415 | 0.0000 | 12.9964 | -2.0568 | 0.8682 |
| Tb927.4.1670 | 28.9155 | 72.3599 | 56.4002 | 24.0415 | 0.0000 | 12.9964 | -2.0568 | 0.8682 |
| Tb927.6.1770 | 28.9155 | 40.2698 | 5.5025 | 1.2653 | 0.0000 | 0.7645 | -5.0481 | 1.8280 |
| Tb927.9.2400 | 28.9155 | 13.8428 | 9.6293 | 0.0000 | 0.0000 | 0.0000 | -6.2764 | 1.9044 |
| Tb927.8.7260 | 28.9155 | 16.3596 | 12.3805 | 0.0000 | 0.0000 | 0.0000 | -6.4137 | 2.1356 |
| Tb927.11.2010 | 28.9155 | 6.9214 | 53.6489 | 0.0000 | 0.0000 | 0.0000 | -7.0360 | 2.9241 |
| Tb927.6.2250 | 28.9155 | 40.2698 | 27.5123 | 0.0000 | 0.0000 | 0.0000 | -7.1570 | 3.5646 |
| Tb927.11.14660 | 28.3254 | 0.6292 | 8.2537 | 0.0000 | 0.0000 | 0.0000 | -5.7811 | 1.1211 |
| Tb927.1.1370 | 28.3254 | 7.5506 | 8.2537 | 0.0000 | 0.0000 | 0.7645 | -5.0962 | 1.2766 |
| Tb927.9.8850 | 28.3254 | 26.4271 | 13.7561 | 1.2653 | 1.9202 | 0.0000 | -4.6841 | 1.6885 |
| Tb927.3.5460 | 27.7353 | 51.5957 | 16.5074 | 37.9602 | 23.0421 | 0.0000 | -0.6694 | 0.1175 |
| Tb927.3.5460 | 27.7353 | 51.5957 | 16.5074 | 37.9602 | 23.0421 | 0.0000 | -0.6694 | 0.1175 |
| Tb927.8.6340 | 27.7353 | 15.7304 | 2.7512 | 0.0000 | 0.0000 | 14.5254 | -1.6157 | 0.2316 |
| Tb927.7.6940 | 27.7353 | 9.4382 | 27.5123 | 16.4494 | 0.0000 | 1.5290 | -1.8328 | 0.4061 |
| Tb927.7.6940 | 27.7353 | 9.4382 | 27.5123 | 16.4494 | 0.0000 | 1.5290 | -1.8328 | 0.4061 |
| Tb927.11.9580 | 27.7353 | 5.6629 | 42.6440 | 12.6534 | 1.9202 | 0.0000 | -2.3868 | 0.5749 |
| Tb927.11.9580 | 27.7353 | 5.6629 | 42.6440 | 12.6534 | 1.9202 | 0.0000 | -2.3868 | 0.5749 |
| Tb927.10.13890 | 27.7353 | 39.0114 | 26.1367 | 0.0000 | 13.4412 | 0.0000 | -2.9134 | 0.7953 |
| Tb927.8.2240 | 27.7353 | 27.6855 | 24.7610 | 0.0000 | 5.7605 | 0.0000 | -4.0711 | 1.3796 |
| Tb927.11.11410 | 27.7353 | 1.8876 | 30.2635 | 0.0000 | 0.0000 | 0.7645 | -5.5246 | 1.5486 |
| Tb927.11.6570 | 27.7353 | 28.3147 | 5.5025 | 0.0000 | 0.0000 | 0.0000 | -6.5113 | 2.1478 |
| Tb927.3.2300 | 27.1452 | 11.3259 | 2.7512 | 0.0000 | 13.4412 | 0.0000 | -1.6985 | 0.2291 |
| Tb927.11.9290 | 27.1452 | 4.4045 | 23.3854 | 0.0000 | 0.0000 | 2.2935 | -4.3002 | 1.1176 |
| Tb927.10.830 | 27.1452 | 7.5506 | 35.7660 | 2.5307 | 1.9202 | 0.0000 | -4.1110 | 1.4005 |
| Tb927.9.9020 | 27.1452 | 23.2810 | 11.0049 | 0.0000 | 0.0000 | 0.0000 | -6.5062 | 2.2676 |
| Tb927.1.4020 | 27.1452 | 48.4496 | 12.3805 | 0.0000 | 0.0000 | 0.0000 | -7.0249 | 3.0756 |
| Tb927.6.3080 | 26.5550 | 36.4945 | 9.6293 | 21.5108 | 0.0000 | 21.4059 | -0.7419 | 0.1386 |
| Tb927.6.3080 | 26.5550 | 36.4945 | 9.6293 | 21.5108 | 0.0000 | 21.4059 | -0.7419 | 0.1386 |
| Tb927.9.6420 | 26.5550 | 91.8656 | 28.8879 | 32.8988 | 0.0000 | 29.8154 | -1.2124 | 0.3378 |
| Tb927.9.6420 | 26.5550 | 91.8656 | 28.8879 | 32.8988 | 0.0000 | 29.8154 | -1.2124 | 0.3378 |
| Tb927.2.4750 | 26.5550 | 16.9888 | 8.2537 | 0.0000 | 1.9202 | 0.0000 | -5.2655 | 1.5019 |
| Tb927.2.4900 | 26.5550 | 21.3934 | 12.3805 | 1.2653 | 0.0000 | 0.0000 | -5.4884 | 1.8160 |
| Tb927.11.5100 | 26.5550 | 25.7979 | 17.8830 | 1.2653 | 0.0000 | 0.7645 | -4.9516 | 1.9261 |
| Tb927.11.9820 | 26.5550 | 15.7304 | 11.0049 | 0.0000 | 0.0000 | 0.0000 | -6.3004 | 1.9697 |
| Tb927.3.3470 | 26.5550 | 22.0226 | 26.1367 | 0.0000 | 0.0000 | 0.0000 | -6.7827 | 2.8215 |
| Tb927.2.3960 | 25.9649 | 2.5169 | 46.7709 | 0.0000 | 36.4833 | 1.5290 | -1.0150 | 0.1522 |
| Tb927.3.970 | 25.9649 | 13.8428 | 12.3805 | 13.9187 | 0.0000 | 0.7645 | -1.8248 | 0.3576 |
| Tb927.3.970 | 25.9649 | 13.8428 | 12.3805 | 13.9187 | 0.0000 | 0.7645 | -1.8248 | 0.3576 |
| Tb927.8.5430 | 25.9649 | 1.8876 | 50.8977 | 12.6534 | 0.0000 | 0.0000 | -2.6269 | 0.5352 |
| Tb927.8.5430 | 25.9649 | 1.8876 | 50.8977 | 12.6534 | 0.0000 | 0.0000 | -2.6269 | 0.5352 |
| Tb927.7.2410 | 25.9649 | 22.6518 | 108.6735 | 25.3068 | 0.0000 | 0.0000 | -2.6263 | 0.7335 |
| Tb927.7.2410 | 25.9649 | 22.6518 | 108.6735 | 25.3068 | 0.0000 | 0.0000 | -2.6263 | 0.7335 |
| Tb927.10.1470 | 25.9649 | 37.7530 | 26.1367 | 11.3881 | 0.0000 | 3.0580 | -2.6055 | 0.9584 |
| Tb927.10.1470 | 25.9649 | 37.7530 | 26.1367 | 11.3881 | 0.0000 | 3.0580 | -2.6055 | 0.9584 |
| Tb927.11.11975 | 25.9649 | 21.3934 | 15.1317 | 0.0000 | 5.7605 | 0.7645 | -3.4457 | 1.0626 |
| Tb927.7.5850 | 25.9649 | 3.7753 | 26.1367 | 0.0000 | 0.0000 | 0.0000 | -6.3603 | 1.9004 |
| Tb927.11.4460 | 25.9649 | 13.8428 | 23.3854 | 0.0000 | 0.0000 | 0.0000 | -6.5405 | 2.3671 |
| Tb927.7.1720 | 25.3748 | 3.1461 | 12.3805 | 0.0000 | 0.0000 | 9.9385 | -1.9585 | 0.2957 |
| Tb927.11.11965 | 25.3748 | 18.2473 | 24.7610 | 0.0000 | 9.6009 | 0.7645 | -2.8633 | 0.8184 |
| Tb927.4.1040 | 25.3748 | 10.6967 | 6.8781 | 2.5307 | 0.0000 | 0.7645 | -3.6578 | 0.9138 |
| Tb927.11.11570 | 25.3748 | 30.8316 | 90.7905 | 17.7148 | 0.0000 | 0.0000 | -3.0432 | 0.9939 |
| Tb927.11.11570 | 25.3748 | 30.8316 | 90.7905 | 17.7148 | 0.0000 | 0.0000 | -3.0432 | 0.9939 |
| Tb927.10.13920 | 25.3748 | 2.5169 | 9.6293 | 0.0000 | 0.0000 | 0.7645 | -4.8615 | 1.0325 |
| Tb927.7.7020 | 25.3748 | 17.6181 | 12.3805 | 1.2653 | 0.0000 | 0.7645 | -4.6130 | 1.4847 |
| Tb927.6.2070 | 25.3748 | 18.8765 | 6.8781 | 0.0000 | 0.0000 | 0.0000 | -6.2428 | 1.8462 |
| Tb927.2.3190 | 25.3748 | 14.4720 | 26.1367 | 0.0000 | 0.0000 | 0.0000 | -6.6019 | 2.4672 |
| Tb927.7.3410 | 25.3748 | 46.5620 | 5.5025 | 0.0000 | 0.0000 | 0.0000 | -6.8422 | 2.5701 |

| | | | | | | | | |
|---|---|---|---|---|---|---|---|---|
| Tb927.11.15240 | 25.3748 | 40.2698 | 20.6342 | 0.0000 | 0.0000 | 0.0000 | -6.9940 | 3.1764 |
| Tb927.7.1670 | 25.3748 | 24.5394 | 38.5172 | 0.0000 | 0.0000 | 0.0000 | -7.0227 | 3.2818 |
| Tb927.11.14500 | 24.7847 | 8.8090 | 33.0147 | 0.0000 | 0.0000 | 5.3515 | -3.4503 | 0.9557 |
| Tb927.11.13420 | 24.7847 | 7.5506 | 1.3756 | 0.0000 | 0.0000 | 0.0000 | -5.6443 | 1.0765 |
| Tb927.11.1650 | 24.7847 | 20.1349 | 20.6342 | 0.0000 | 0.0000 | 4.5870 | -3.6260 | 1.0866 |
| Tb927.11.12920 | 24.7847 | 15.1012 | 20.6342 | 0.0000 | 3.8403 | 0.7645 | -3.9146 | 1.2785 |
| Tb927.10.2670 | 24.7847 | 9.4382 | 33.0147 | 2.5307 | 0.0000 | 0.7645 | -4.2836 | 1.5149 |
| Tb927.11.665 | 24.7847 | 13.8428 | 5.5025 | 0.0000 | 0.0000 | 0.0000 | -6.0308 | 1.5604 |
| Tb927.11.14400 | 24.7847 | 10.6967 | 20.6342 | 0.0000 | 0.0000 | 0.0000 | -6.3693 | 2.0838 |
| Tb927.6.2020 | 24.7847 | 20.1349 | 23.3854 | 1.2653 | 0.0000 | 0.0000 | -5.6653 | 2.0902 |
| Tb927.8.490 | 24.1946 | 1.2584 | 5.5025 | 0.0000 | 23.0421 | 5.3515 | -0.1610 | 0.0165 |
| Tb927.3.1460 | 24.1946 | 21.3934 | 20.6342 | 11.3881 | 0.0000 | 8.4095 | -1.6978 | 0.4518 |
| Tb927.3.1460 | 24.1946 | 21.3934 | 20.6342 | 11.3881 | 0.0000 | 8.4095 | -1.6978 | 0.4518 |
| Tb927.7.5990 | 24.1946 | 26.4271 | 16.5074 | 5.0614 | 0.0000 | 6.1160 | -2.5049 | 0.8058 |
| Tb927.9.13060 | 24.1946 | 0.6292 | 2.7512 | 0.0000 | 0.0000 | 0.0000 | -5.3525 | 0.8282 |
| Tb927.11.6080 | 24.1946 | 20.1349 | 27.5123 | 0.0000 | 0.0000 | 4.5870 | -3.7468 | 1.2177 |
| Tb927.2.2830 | 24.1946 | 17.6181 | 13.7561 | 0.0000 | 1.9202 | 0.0000 | -5.3663 | 1.6620 |
| Tb927.9.5460 | 24.1946 | 27.0563 | 15.1317 | 0.0000 | 0.0000 | 0.7645 | -5.6786 | 2.0388 |
| Tb927.8.7210 | 24.1946 | 29.5732 | 17.8830 | 1.2653 | 0.0000 | 0.0000 | -5.7386 | 2.1752 |
| Tb927.7.4710 | 24.1946 | 16.9888 | 28.8879 | 0.0000 | 0.0000 | 0.0000 | -6.6879 | 2.6285 |
| Tb927.11.13230 | 23.6045 | 11.3259 | 53.6489 | 0.0000 | 23.0421 | 0.0000 | -1.9998 | 0.3900 |
| Tb927.8.2560 | 23.6045 | 11.3259 | 15.1317 | 1.2653 | 0.0000 | 6.8805 | -2.4984 | 0.6015 |
| Tb927.11.12850 | 23.6045 | 61.0340 | 30.2635 | 0.0000 | 0.0000 | 17.5834 | -2.6226 | 0.7584 |
| Tb927.5.4575 | 23.6045 | 13.2135 | 12.3805 | 3.7960 | 1.9202 | 0.0000 | -3.1834 | 0.8252 |
| Tb927.7.6900 | 23.6045 | 1.8876 | 17.8830 | 2.5307 | 0.0000 | 0.0000 | -4.0801 | 0.8500 |
| Tb927.7.5940 | 23.6045 | 25.1686 | 9.6293 | 0.0000 | 0.0000 | 3.8225 | -3.7196 | 1.0157 |
| Tb927.7.100 | 23.6045 | 12.5843 | 5.5025 | 1.2653 | 0.0000 | 0.0000 | -4.9488 | 1.1940 |
| Tb927.7.6150 | 23.6045 | 20.7641 | 55.0245 | 0.0000 | 0.0000 | 6.8805 | -3.6619 | 1.3548 |
| Tb927.4.2780 | 23.0144 | 4.4045 | 15.1317 | 2.5307 | 0.0000 | 0.0000 | -4.0572 | 0.8874 |
| Tb927.11.2620 | 23.0144 | 42.1575 | 5.5025 | 0.0000 | 3.8403 | 0.0000 | -4.5225 | 1.3248 |
| Tb927.11.12450 | 23.0144 | 19.5057 | 17.8830 | 0.0000 | 1.9202 | 0.7645 | -4.6739 | 1.6134 |
| Tb927.10.3390 | 23.0144 | 25.7979 | 15.1317 | 0.0000 | 0.0000 | 0.0000 | -6.5621 | 2.4055 |
| Tb927.5.970 | 22.4243 | 0.6292 | 5.5025 | 0.0000 | 23.0421 | 6.1160 | -0.0018 | 0.0003 |
| Tb927.4.3810 | 22.4243 | 7.5506 | 1.3756 | 0.0000 | 0.0000 | 0.0000 | -5.5397 | 1.0074 |
| Tb927.11.12365 | 22.4243 | 1.8876 | 22.0098 | 0.0000 | 0.0000 | 0.0000 | -6.0896 | 1.5149 |
| Tb927.5.4300 | 22.4243 | 33.3485 | 15.1317 | 1.2653 | 0.0000 | 0.7645 | -4.9671 | 1.9106 |
| Tb927.11.16580 | 22.4243 | 22.0226 | 19.2586 | 0.0000 | 0.0000 | 0.0000 | -6.5544 | 2.4212 |
| Tb927.11.6890 | 22.4243 | 35.2361 | 24.7610 | 0.0000 | 0.0000 | 0.7645 | -5.9857 | 2.5046 |
| Tb927.11.14570 | 21.8342 | 11.9551 | 12.3805 | 0.0000 | 0.0000 | 36.6959 | -0.3032 | 0.0314 |
| Tb927.6.2260 | 21.8342 | 32.7192 | 12.3805 | 22.7761 | 11.5210 | 0.0000 | -0.9869 | 0.1761 |
| Tb927.6.2260 | 21.8342 | 32.7192 | 12.3805 | 22.7761 | 11.5210 | 0.0000 | -0.9869 | 0.1761 |
| Tb927.4.4370 | 21.8342 | 16.3596 | 13.7561 | 1.2653 | 0.0000 | 6.8805 | -2.5498 | 0.6410 |
| Tb927.9.5730 | 21.8342 | 0.6292 | 24.7610 | 1.2653 | 0.0000 | 0.0000 | -5.1104 | 1.1434 |
| Tb927.11.14995 | 21.8342 | 35.2361 | 6.8781 | 0.0000 | 1.9202 | 0.0000 | -5.5732 | 1.7929 |
| Tb927.7.6840 | 21.8342 | 35.2361 | 30.2635 | 0.0000 | 3.8403 | 0.0000 | -4.8944 | 1.9052 |
| Tb927.11.12540 | 21.8342 | 33.9777 | 19.2586 | 0.0000 | 0.0000 | 0.0000 | -6.7927 | 2.7982 |
| Tb927.6.1230 | 21.2440 | 87.4611 | 13.7561 | 0.0000 | 21.1219 | 21.4059 | -1.5327 | 0.3951 |
| Tb927.6.1980 | 21.2440 | 0.6292 | 1.3756 | 0.0000 | 0.0000 | 0.7645 | -4.1830 | 0.5725 |
| Tb927.10.13180 | 21.2440 | 3.7753 | 30.2635 | 0.0000 | 0.0000 | 4.5870 | -3.4071 | 0.7955 |
| Tb927.8.5960 | 21.2440 | 3.7753 | 5.5025 | 0.0000 | 0.0000 | 0.0000 | -5.4973 | 1.0342 |
| Tb927.10.9080 | 21.2440 | 5.0337 | 11.0049 | 1.2653 | 0.0000 | 0.0000 | -4.7790 | 1.0626 |
| Tb927.3.4910 | 21.2440 | 13.2135 | 12.3805 | 0.0000 | 1.9202 | 0.0000 | -5.1154 | 1.3941 |
| Tb927.11.11300 | 21.2440 | 5.6629 | 50.8977 | 0.0000 | 0.0000 | 0.7645 | -5.8941 | 2.0838 |
| Tb927.1.4760 | 21.2440 | 47.8204 | 24.7610 | 0.0000 | 1.9202 | 0.7645 | -5.3187 | 2.4575 |
| Tb927.10.11620 | 21.2440 | 29.5732 | 42.6440 | 0.0000 | 0.0000 | 0.0000 | -7.1018 | 3.4134 |
| Tb927.2.960 | 20.6539 | 32.7192 | 6.8781 | 0.0000 | 3.8403 | 5.3515 | -2.6970 | 0.7326 |
| Tb927.10.15710 | 20.6539 | 26.4271 | 22.0098 | 0.0000 | 0.0000 | 8.4095 | -2.9014 | 0.7658 |
| Tb927.4.200 | 20.6539 | 21.3934 | 30.2635 | 8.8574 | 0.0000 | 0.0000 | -3.0235 | 0.7971 |
| Tb927.6.4570 | 20.6539 | 32.7192 | 6.8781 | 0.0000 | 5.7605 | 0.0000 | -3.6067 | 0.8928 |
| Tb927.3.5410 | 20.6539 | 15.7304 | 1.3756 | 0.0000 | 0.0000 | 0.0000 | -5.8078 | 1.2246 |
| Tb927.1.1170 | 20.6539 | 10.6967 | 37.1416 | 0.0000 | 3.8403 | 0.7645 | -4.0871 | 1.4076 |
| Tb927.1.3270 | 20.6539 | 8.8090 | 12.3805 | 0.0000 | 0.0000 | 0.0000 | -5.9485 | 1.5240 |
| Tb927.9.9010 | 20.6539 | 8.8090 | 27.5123 | 0.0000 | 0.0000 | 0.0000 | -6.3872 | 2.0826 |
| Tb927.8.2735 | 20.6539 | 34.6069 | 17.8830 | 0.0000 | 0.0000 | 0.0000 | -6.7555 | 2.7149 |
| Tb927.11.4950 | 20.6539 | 41.5283 | 41.2684 | 0.0000 | 1.9202 | 0.7645 | -5.4566 | 2.7150 |
| Tb927.10.3570 | 20.0638 | 15.1012 | 12.3805 | 0.0000 | 1.9202 | 19.8769 | -1.0785 | 0.1693 |
| Tb927.4.850 | 20.0638 | 9.4382 | 27.5123 | 20.2454 | 3.8403 | 0.0000 | -1.2449 | 0.2160 |
| Tb927.4.850 | 20.0638 | 9.4382 | 27.5123 | 20.2454 | 3.8403 | 0.0000 | -1.2449 | 0.2160 |
| Tb927.4.2700 | 20.0638 | 1.2584 | 6.8781 | 3.7960 | 0.0000 | 1.5290 | -2.3659 | 0.3743 |
| Tb927.5.4540 | 20.0638 | 25.7979 | 17.8830 | 0.0000 | 7.6807 | 0.7645 | -3.0777 | 0.8998 |

| | | | | | | | | |
|---|---|---|---|---|---|---|---|---|
| Tb927.2.725 | 20.0638 | 15.1012 | 1.3756 | 0.0000 | 0.0000 | 0.0000 | -5.7605 | 1.1867 |
| Tb927.3.4880 | 20.0638 | 23.9102 | 15.1317 | 0.0000 | 1.9202 | 0.0000 | -5.4563 | 1.7784 |
| Tb927.11.6980 | 20.0638 | 25.1686 | 26.1367 | 0.0000 | 0.0000 | 0.7645 | -5.7765 | 2.1980 |
| Tb927.1.750 | 20.0638 | 8.1798 | 42.6440 | 0.0000 | 0.0000 | 0.0000 | -6.6990 | 2.4594 |
| Tb927.9.8760 | 19.4737 | 7.5506 | 6.8781 | 20.2454 | 0.0000 | 10.7030 | -0.1212 | 0.0146 |
| Tb927.9.8760 | 19.4737 | 7.5506 | 6.8781 | 20.2454 | 0.0000 | 10.7030 | -0.1212 | 0.0146 |
| Tb927.4.4380 | 19.4737 | 66.0677 | 33.0147 | 32.8988 | 0.0000 | 32.1089 | -0.8463 | 0.1919 |
| Tb927.4.4380 | 19.4737 | 66.0677 | 33.0147 | 32.8988 | 0.0000 | 32.1089 | -0.8463 | 0.1919 |
| Tb927.10.14110 | 19.4737 | 3.1461 | 5.5025 | 0.0000 | 0.0000 | 0.0000 | -5.3787 | 0.9514 |
| Tb927.8.5890 | 19.4737 | 10.6967 | 9.6293 | 0.0000 | 0.0000 | 0.7645 | -4.9453 | 1.1966 |
| Tb927.10.8295 | 19.4737 | 14.4720 | 2.7512 | 0.0000 | 0.0000 | 0.0000 | -5.7661 | 1.2530 |
| Tb927.7.4350 | 19.4737 | 1.2584 | 27.5123 | 0.0000 | 0.0000 | 0.0000 | -6.1458 | 1.5188 |
| Tb927.4.1270 | 19.4737 | 31.4608 | 11.0049 | 0.0000 | 0.0000 | 0.0000 | -6.5179 | 2.2681 |
| Tb927.7.5290 | 18.8836 | 1.8876 | 8.2537 | 35.4295 | 0.0000 | 0.0000 | 0.2869 | 0.0255 |
| Tb927.7.5290 | 18.8836 | 1.8876 | 8.2537 | 35.4295 | 0.0000 | 0.0000 | 0.2869 | 0.0255 |
| Tb927.6.1580 | 18.8836 | 72.9891 | 46.7709 | 0.0000 | 51.8446 | 109.3231 | 0.2231 | 0.0365 |
| Tb927.8.1560 | 18.8836 | 8.8090 | 11.0049 | 1.2653 | 0.0000 | 9.9385 | -1.7031 | 0.2970 |
| Tb927.4.1750 | 18.8836 | 3.7753 | 9.6293 | 2.5307 | 0.0000 | 1.5290 | -2.9182 | 0.5765 |
| Tb927.4.310 | 18.8836 | 8.8090 | 4.1268 | 0.0000 | 1.9202 | 0.0000 | -4.5531 | 0.8998 |
| Tb927.6.2150 | 18.8836 | 11.9551 | 1.3756 | 0.0000 | 0.0000 | 0.0000 | -5.5788 | 1.0528 |
| Tb927.7.2480 | 18.8836 | 10.0675 | 15.1317 | 0.0000 | 0.0000 | 0.7645 | -5.0873 | 1.3441 |
| Tb927.10.6470 | 18.8836 | 10.0675 | 9.6293 | 0.0000 | 0.0000 | 0.0000 | -5.8329 | 1.4112 |
| Tb927.10.2470 | 18.8836 | 16.9888 | 12.3805 | 0.0000 | 0.0000 | 0.7645 | -5.2203 | 1.4817 |
| Tb927.9.6450 | 18.8836 | 11.3259 | 22.0098 | 0.0000 | 1.9202 | 0.0000 | -5.2680 | 1.5448 |
| Tb927.9.1720 | 18.8836 | 22.0226 | 5.5025 | 0.0000 | 0.0000 | 0.0000 | -6.1034 | 1.6539 |
| Tb927.10.940 | 18.8836 | 15.1012 | 11.0049 | 0.0000 | 0.0000 | 0.0000 | -6.0547 | 1.6712 |
| Tb927.10.7020 | 18.8836 | 27.6855 | 5.5025 | 0.0000 | 0.0000 | 0.0000 | -6.2696 | 1.8432 |
| Tb927.9.8880 | 18.8836 | 33.9777 | 16.5074 | 0.0000 | 0.0000 | 0.7645 | -5.7412 | 2.1005 |
| Tb927.11.4050 | 18.2935 | 13.8428 | 12.3805 | 0.0000 | 0.0000 | 33.6379 | -0.3734 | 0.0412 |
| Tb927.9.11720 | 18.2935 | 4.4045 | 4.1268 | 0.0000 | 0.0000 | 0.0000 | -5.3121 | 0.9163 |
| Tb927.10.6670 | 18.2935 | 17.6181 | 2.7512 | 1.2653 | 0.0000 | 0.7645 | -4.1065 | 0.9438 |
| Tb927.3.4170 | 18.2935 | 13.2135 | 4.1268 | 0.0000 | 0.0000 | 0.0000 | -5.7227 | 1.2496 |
| Tb927.8.5300 | 18.2935 | 21.3934 | 9.6293 | 0.0000 | 0.0000 | 0.0000 | -6.1887 | 1.8280 |
| Tb927.10.6770 | 18.2935 | 38.3822 | 24.7610 | 0.0000 | 1.9202 | 2.2935 | -4.2362 | 1.8283 |
| Tb927.1.2670 | 18.2935 | 7.5506 | 27.5123 | 0.0000 | 0.0000 | 0.0000 | -6.2914 | 1.9225 |
| Tb927.11.7350 | 18.2935 | 28.9439 | 38.5172 | 1.2653 | 0.0000 | 2.2935 | -4.3826 | 2.0090 |
| Tb927.11.1630 | 18.2935 | 23.9102 | 35.7660 | 0.0000 | 0.0000 | 0.0000 | -6.8402 | 2.8893 |
| Tb927.10.9230 | 18.2935 | 8.8090 | 70.1563 | 0.0000 | 0.0000 | 0.0000 | -7.1532 | 3.0550 |
| Tb927.8.8190 | 17.7034 | 0.6292 | 17.8830 | 0.0000 | 0.0000 | 12.9964 | -1.4160 | 0.1677 |
| Tb927.10.4410 | 17.7034 | 8.8090 | 1.3756 | 0.0000 | 0.0000 | 0.0000 | -5.3709 | 0.9179 |
| Tb927.4.3060 | 17.7034 | 10.6967 | 22.0098 | 0.0000 | 1.9202 | 2.2935 | -3.5484 | 1.0208 |
| Tb927.8.3130 | 17.7034 | 1.8876 | 15.1317 | 0.0000 | 0.0000 | 0.0000 | -5.6748 | 1.1553 |
| Tb927.2.680 | 17.7034 | 35.8653 | 27.5123 | 0.0000 | 1.9202 | 3.8225 | -3.7320 | 1.5196 |
| Tb927.8.6730 | 17.7034 | 22.0226 | 12.3805 | 1.2653 | 0.0000 | 0.0000 | -5.2729 | 1.5710 |
| Tb927.1.4480 | 17.7034 | 17.6181 | 9.6293 | 0.0000 | 0.0000 | 0.0000 | -6.0545 | 1.6642 |
| Tb927.4.2450 | 17.7034 | 18.8765 | 9.6293 | 0.0000 | 0.0000 | 0.0000 | -6.0945 | 1.7096 |
| Tb927.10.12620 | 17.7034 | 22.0226 | 31.6391 | 0.0000 | 0.0000 | 1.5290 | -5.1110 | 1.8432 |
| Tb927.11.5810 | 17.7034 | 11.3259 | 38.5172 | 0.0000 | 0.0000 | 0.0000 | -6.6298 | 2.4282 |
| Tb927.1.1025 | 17.1133 | 1.2584 | 5.5025 | 26.5721 | 0.0000 | 0.7645 | 0.1923 | 0.0187 |
| Tb927.1.1025 | 17.1133 | 1.2584 | 5.5025 | 26.5721 | 0.0000 | 0.7645 | 0.1923 | 0.0187 |
| Tb927.6.4460 | 17.1133 | 3.1461 | 20.6342 | 0.0000 | 5.7605 | 0.0000 | -2.9907 | 0.5364 |
| Tb927.8.3910 | 17.1133 | 7.5506 | 6.8781 | 0.0000 | 3.8403 | 0.0000 | -3.2634 | 0.5534 |
| Tb927.1.4040 | 17.1133 | 0.6292 | 26.1367 | 0.0000 | 0.0000 | 0.0000 | -6.0085 | 1.3329 |
| Tb927.4.2420 | 17.1133 | 40.2698 | 13.7561 | 0.0000 | 0.0000 | 3.0580 | -4.2750 | 1.4146 |
| Tb927.10.6590 | 17.1133 | 26.4271 | 8.2537 | 0.0000 | 0.0000 | 0.0000 | -6.2604 | 1.8876 |
| Tb927.11.3060 | 17.1133 | 5.6629 | 33.0147 | 0.0000 | 0.0000 | 0.0000 | -6.3537 | 1.9417 |
| Tb927.8.5640 | 17.1133 | 32.0900 | 27.5123 | 1.2653 | 0.0000 | 0.0000 | -5.8336 | 2.3004 |
| Tb927.11.11140 | 17.1133 | 26.4271 | 56.4002 | 0.0000 | 0.0000 | 0.0000 | -7.1953 | 3.4710 |
| Tb927.9.7170 | 16.5231 | 28.3147 | 12.3805 | 96.1658 | 0.0000 | 6.8805 | 0.8463 | 0.1489 |
| Tb927.11.9230 | 16.5231 | 1.2584 | 5.5025 | 2.5307 | 0.0000 | 1.5290 | -2.4630 | 0.3613 |
| Tb927.1.2390 | 16.5231 | 11.3259 | 2.7512 | 0.0000 | 0.0000 | 4.5870 | -2.6098 | 0.3989 |
| Tb927.4.3500 | 16.5231 | 3.7753 | 5.5025 | 0.0000 | 0.0000 | 0.0000 | -5.2540 | 0.8867 |
| Tb927.11.6640 | 16.5231 | 9.4382 | 31.6391 | 1.2653 | 0.0000 | 0.0000 | -5.4058 | 1.6746 |
| Tb927.8.8150 | 16.5231 | 32.7192 | 4.1268 | 0.0000 | 0.0000 | 0.0000 | -6.3055 | 1.8256 |
| Tb927.6.2970 | 16.5231 | 42.1575 | 20.6342 | 0.0000 | 0.0000 | 0.7645 | -5.9325 | 2.3472 |
| Tb927.10.7680 | 16.5231 | 50.3373 | 28.8879 | 0.0000 | 0.0000 | 1.5290 | -5.5251 | 2.3842 |
| Tb927.4.3110 | 16.5231 | 32.7192 | 20.6342 | 0.0000 | 0.0000 | 0.0000 | -6.6878 | 2.6036 |
| Tb927.10.10210 | 16.5231 | 42.1575 | 31.6391 | 1.2653 | 0.0000 | 0.0000 | -6.0717 | 2.6281 |
| Tb927.4.4010 | 15.9330 | 1.8876 | 1.3756 | 0.0000 | 0.0000 | 0.7645 | -3.9080 | 0.5040 |
| Tb927.11.510 | 15.9330 | 8.1798 | 20.6342 | 1.2653 | 0.0000 | 0.0000 | -5.0402 | 1.3248 |

| | | | | | | | | |
|---|---|---|---|---|---|---|---|---|
| Tb927.11.8770 | 15.9330 | 10.6967 | 11.0049 | 0.0000 | 0.0000 | 0.0000 | -5.7955 | 1.3862 |
| Tb927.8.5220 | 15.9330 | 0.6292 | 49.5221 | 0.0000 | 0.0000 | 0.0000 | -6.5969 | 1.8466 |
| Tb927.10.4970 | 15.9330 | 7.5506 | 66.0294 | 0.0000 | 0.0000 | 0.0000 | -7.0330 | 2.8174 |
| Tb927.7.5790 | 15.9330 | 52.2249 | 56.4002 | 1.2653 | 0.0000 | 1.5290 | -5.2725 | 2.9588 |
| Tb927.10.13730 | 15.3429 | 0.6292 | 72.9075 | 0.0000 | 5.7605 | 48.1633 | -0.6915 | 0.0923 |
| Tb927.7.7120 | 15.3429 | 1.2584 | 2.7512 | 2.5307 | 0.0000 | 0.0000 | -2.9118 | 0.3401 |
| Tb927.10.2260 | 15.3429 | 1.2584 | 6.8781 | 1.2653 | 0.0000 | 0.0000 | -4.1001 | 0.6239 |
| Tb927.11.6190 | 15.3429 | 8.1798 | 8.2537 | 0.0000 | 1.9202 | 0.7645 | -3.7309 | 0.7864 |
| Tb927.10.9070 | 15.3429 | 14.4720 | 52.2733 | 1.2653 | 0.0000 | 0.0000 | -5.9201 | 2.2829 |
| Tb927.2.2580 | 15.3429 | 32.7192 | 16.5074 | 0.0000 | 0.0000 | 0.0000 | -6.5752 | 2.3925 |
| Tb927.7.4820 | 15.3429 | 24.5394 | 34.3903 | 0.0000 | 0.0000 | 0.0000 | -6.7700 | 2.7347 |
| Tb927.10.13990 | 14.7528 | 33.9777 | 1.3756 | 29.1028 | 0.0000 | 7.6450 | -0.4489 | 0.0566 |
| Tb927.10.13990 | 14.7528 | 33.9777 | 1.3756 | 29.1028 | 0.0000 | 7.6450 | -0.4489 | 0.0566 |
| Tb927.11.2990 | 14.7528 | 0.6292 | 1.3756 | 2.5307 | 1.9202 | 0.0000 | -1.9816 | 0.2101 |
| Tb927.3.4810 | 14.7528 | 1.8876 | 4.1268 | 0.0000 | 0.0000 | 0.0000 | -4.9414 | 0.6831 |
| Tb927.8.920 | 14.7528 | 38.3822 | 19.2586 | 3.7960 | 3.8403 | 0.0000 | -3.3578 | 1.1292 |
| Tb927.10.6280 | 14.7528 | 18.2473 | 12.3805 | 1.2653 | 0.0000 | 0.0000 | -5.0693 | 1.3745 |
| Tb927.6.3470 | 14.7528 | 15.1012 | 8.2537 | 0.0000 | 0.0000 | 0.0000 | -5.8161 | 1.3970 |
| Tb927.11.8850 | 14.7528 | 67.3261 | 12.3805 | 1.2653 | 1.9202 | 0.0000 | -5.1523 | 2.0838 |
| Tb927.8.3230 | 14.7528 | 16.3596 | 42.6440 | 0.0000 | 1.9202 | 0.0000 | -5.7661 | 2.1056 |
| Tb927.3.1800 | 14.7528 | 33.9777 | 12.3805 | 0.0000 | 0.0000 | 0.0000 | -6.4974 | 2.2251 |
| Tb927.5.310 | 14.1627 | 3.1461 | 6.8781 | 0.0000 | 3.8403 | 1.5290 | -2.2461 | 0.3416 |
| Tb927.11.15780 | 14.1627 | 23.2810 | 17.8830 | 0.0000 | 11.5210 | 0.0000 | -2.3737 | 0.4572 |
| Tb927.4.1390 | 14.1627 | 0.6292 | 4.1268 | 0.0000 | 0.0000 | 0.0000 | -4.8061 | 0.5949 |
| Tb927.11.15640 | 14.1627 | 22.6518 | 4.1268 | 2.5307 | 0.0000 | 0.0000 | -4.0092 | 0.8493 |
| Tb927.11.15340 | 14.1627 | 26.4271 | 42.6440 | 8.8574 | 0.0000 | 0.7645 | -3.0915 | 1.0230 |
| Tb927.11.1450 | 14.1627 | 15.7304 | 1.3756 | 0.0000 | 0.0000 | 0.0000 | -5.5357 | 1.0251 |
| Tb927.9.10340 | 14.1627 | 17.6181 | 1.3756 | 0.0000 | 0.0000 | 0.0000 | -5.6202 | 1.0825 |
| Tb927.9.11350 | 14.1627 | 6.9214 | 16.5074 | 0.0000 | 0.0000 | 0.0000 | -5.7886 | 1.3650 |
| Tb927.1.3450 | 14.1627 | 13.8428 | 9.6293 | 0.0000 | 0.0000 | 0.0000 | -5.7968 | 1.3869 |
| Tb927.10.1320 | 14.1627 | 34.6069 | 9.6293 | 0.0000 | 0.0000 | 0.7645 | -5.4976 | 1.7107 |
| Tb927.10.9600 | 14.1627 | 32.7192 | 19.2586 | 0.0000 | 0.0000 | 0.0000 | -6.6086 | 2.4456 |
| Tb927.10.15270 | 14.1627 | 27.0563 | 24.7610 | 0.0000 | 0.0000 | 0.0000 | -6.6022 | 2.4634 |
| Tb927.9.17640 | 13.5726 | 5.0337 | 46.7709 | 0.0000 | 23.0421 | 55.0438 | 0.2803 | 0.0388 |
| Tb927.3.2850 | 13.5726 | 1.8876 | 6.8781 | 2.5307 | 9.6009 | 0.0000 | -0.9462 | 0.1049 |
| Tb927.5.1790 | 13.5726 | 36.4945 | 6.8781 | 0.0000 | 28.8026 | 0.0000 | -1.0303 | 0.1326 |
| Tb927.8.1750 | 13.5726 | 2.5169 | 8.2537 | 0.0000 | 9.6009 | 0.0000 | -1.4246 | 0.1526 |
| Tb927.5.1840 | 13.5726 | 4.4045 | 9.6293 | 30.3682 | 0.0000 | 28.2864 | 1.1035 | 0.2021 |
| Tb927.5.1840 | 13.5726 | 4.4045 | 9.6293 | 30.3682 | 0.0000 | 28.2864 | 1.1035 | 0.2021 |
| Tb927.10.1770 | 13.5726 | 11.3259 | 24.7610 | 0.0000 | 15.3614 | 0.0000 | -1.7645 | 0.2734 |
| Tb927.11.11130 | 13.5726 | 16.9888 | 20.6342 | 0.0000 | 17.2815 | 0.7645 | -1.5776 | 0.2777 |
| Tb927.11.4020 | 13.5726 | 2.5169 | 4.1268 | 0.0000 | 1.9202 | 0.0000 | -3.8866 | 0.5492 |
| Tb927.11.900 | 13.5726 | 11.9551 | 56.4002 | 10.1227 | 5.7605 | 0.0000 | -2.3934 | 0.6482 |
| Tb927.11.900 | 13.5726 | 11.9551 | 56.4002 | 10.1227 | 5.7605 | 0.0000 | -2.3934 | 0.6482 |
| Tb927.10.14410 | 13.5726 | 2.5169 | 5.5025 | 0.0000 | 0.0000 | 0.0000 | -4.9956 | 0.7256 |
| Tb927.5.296b | 13.5726 | 4.4045 | 4.1268 | 0.0000 | 0.0000 | 0.0000 | -5.0318 | 0.7548 |
| Tb927.9.7190 | 13.5726 | 36.4945 | 28.8879 | 0.0000 | 0.0000 | 3.8225 | -4.1167 | 1.4569 |
| Tb927.9.6040 | 12.9825 | 1.8876 | 6.8781 | 0.0000 | 1.9202 | 19.1124 | -0.0141 | 0.0015 |
| Tb927.11.5410 | 12.9825 | 50.3373 | 8.2537 | 30.3682 | 48.0043 | 0.0000 | 0.1084 | 0.0142 |
| Tb927.11.5410 | 12.9825 | 50.3373 | 8.2537 | 30.3682 | 48.0043 | 0.0000 | 0.1084 | 0.0142 |
| Tb927.11.1640 | 12.9825 | 11.9551 | 15.1317 | 0.0000 | 11.5210 | 22.1704 | -0.2334 | 0.0286 |
| Tb927.7.2240 | 12.9825 | 6.9214 | 23.3854 | 0.0000 | 23.0421 | 0.0000 | -0.9511 | 0.1127 |
| Tb927.10.1620 | 12.9825 | 10.0675 | 12.3805 | 16.4494 | 0.0000 | 0.0000 | -1.1028 | 0.1345 |
| Tb927.10.1620 | 12.9825 | 10.0675 | 12.3805 | 16.4494 | 0.0000 | 0.0000 | -1.1028 | 0.1345 |
| Tb927.4.1240 | 12.9825 | 0.6292 | 5.5025 | 0.0000 | 1.9202 | 4.5870 | -1.5178 | 0.1686 |
| Tb927.8.3650 | 12.9825 | 0.6292 | 5.5025 | 0.0000 | 0.0000 | 0.7645 | -3.8928 | 0.5031 |
| Tb927.8.5690 | 12.9825 | 1.2584 | 2.7512 | 0.0000 | 0.0000 | 0.0000 | -4.6533 | 0.5459 |
| Tb927.10.4630 | 12.9825 | 0.6292 | 4.1268 | 0.0000 | 0.0000 | 0.0000 | -4.7127 | 0.5595 |
| Tb927.11.13890 | 12.9825 | 18.2473 | 2.7512 | 0.0000 | 0.0000 | 3.0580 | -3.2929 | 0.5823 |
| Tb927.10.1280 | 12.9825 | 1.2584 | 4.1268 | 0.0000 | 0.0000 | 0.0000 | -4.7634 | 0.5963 |
| Tb927.3.4240 | 12.9825 | 45.9328 | 30.2635 | 2.5307 | 0.0000 | 16.8189 | -2.1240 | 0.5997 |
| Tb927.11.12220 | 12.9825 | 20.1349 | 4.1268 | 0.0000 | 3.8403 | 1.5290 | -2.8906 | 0.6067 |
| Tb927.10.1930 | 12.9825 | 5.6629 | 8.2537 | 0.0000 | 0.0000 | 0.0000 | -5.3106 | 0.9527 |
| Tb927.8.6010 | 12.9825 | 30.2024 | 6.8781 | 0.0000 | 0.0000 | 0.0000 | -6.2118 | 1.7784 |
| Tb927.11.15690 | 12.9825 | 18.2473 | 17.8830 | 0.0000 | 0.0000 | 0.0000 | -6.1767 | 1.8466 |
| Tb927.4.3520 | 12.9825 | 62.9216 | 4.1268 | 0.0000 | 0.0000 | 0.7645 | -5.9536 | 2.0000 |
| Tb927.7.6650 | 12.9825 | 75.5059 | 6.8781 | 0.0000 | 0.0000 | 0.7645 | -6.2043 | 2.3472 |
| Tb927.9.5650 | 12.9825 | 47.1912 | 16.5074 | 0.0000 | 0.0000 | 0.0000 | -6.8241 | 2.6894 |
| Tb927.7.1850 | 12.3924 | 3.7753 | 2.7512 | 1.2653 | 0.0000 | 11.4675 | -0.5267 | 0.0516 |
| Tb927.6.4410 | 12.3924 | 4.4045 | 15.1317 | 0.0000 | 9.6009 | 0.0000 | -1.8242 | 0.2398 |

| | | | | | | | | |
|---|---|---|---|---|---|---|---|---|
| Tb927.10.4550 | 12.3924 | 11.3259 | 20.6342 | 0.0000 | 7.6807 | 4.5870 | -1.8803 | 0.3950 |
| Tb927.9.15850 | 12.3924 | 8.8090 | 5.5025 | 0.0000 | 1.9202 | 2.2935 | -2.6540 | 0.4636 |
| Tb927.4.3990 | 12.3924 | 1.8876 | 5.5025 | 0.0000 | 0.0000 | 0.0000 | -4.8685 | 0.6582 |
| Tb927.10.4330 | 12.3924 | 16.9888 | 17.8830 | 0.0000 | 1.9202 | 4.5870 | -2.7846 | 0.6967 |
| Tb927.10.6340 | 12.3924 | 11.9551 | 4.1268 | 0.0000 | 0.0000 | 0.7645 | -4.4694 | 0.8315 |
| Tb927.10.600 | 12.3924 | 6.9214 | 5.5025 | 0.0000 | 0.0000 | 0.0000 | -5.1975 | 0.8739 |
| Tb927.5.1830 | 12.3924 | 15.7304 | 23.3854 | 2.5307 | 0.0000 | 3.0580 | -3.0818 | 0.9024 |
| Tb927.11.13010 | 12.3924 | 10.0675 | 12.3805 | 0.0000 | 0.0000 | 0.0000 | -5.6819 | 1.2760 |
| Tb927.7.1480 | 12.3924 | 16.9888 | 6.8781 | 0.0000 | 0.0000 | 0.0000 | -5.7452 | 1.3129 |
| Tb927.10.5140 | 12.3924 | 12.5843 | 20.6342 | 0.0000 | 0.0000 | 0.0000 | -6.0669 | 1.6915 |
| Tb927.10.10350 | 12.3924 | 18.2473 | 24.7610 | 0.0000 | 0.0000 | 0.0000 | -6.3476 | 2.0760 |
| Tb927.11.16620 | 12.3924 | 33.9777 | 33.0147 | 1.2653 | 0.0000 | 0.7645 | -5.1204 | 2.0908 |
| Tb927.11.6700 | 12.3924 | 19.5057 | 27.5123 | 0.0000 | 0.0000 | 0.0000 | -6.4478 | 2.2068 |
| Tb927.11.12560 | 12.3924 | 53.4834 | 6.8781 | 0.0000 | 0.0000 | 0.0000 | -6.7512 | 2.3841 |
| Tb927.5.1320 | 12.3924 | 24.5394 | 45.3952 | 0.0000 | 0.0000 | 0.0000 | -6.9159 | 2.9052 |
| Tb927.4.4830 | 11.8022 | 8.1798 | 9.6293 | 12.6534 | 1.9202 | 0.0000 | -1.0300 | 0.1335 |
| Tb927.4.4830 | 11.8022 | 8.1798 | 9.6293 | 12.6534 | 1.9202 | 0.0000 | -1.0300 | 0.1335 |
| Tb927.3.4070 | 11.8022 | 1.8876 | 2.7512 | 43.0216 | 0.0000 | 0.7645 | 1.4008 | 0.1884 |
| Tb927.2.340 | 11.8022 | 2.5169 | 1.3756 | 1.2653 | 0.0000 | 1.5290 | -2.4099 | 0.2809 |
| Tb927.7.4000 | 11.8022 | 5.6629 | 15.1317 | 0.0000 | 5.7605 | 0.0000 | -2.6533 | 0.4218 |
| Tb927.4.4870 | 11.2121 | 10.6967 | 15.1317 | 13.9187 | 0.0000 | 0.0000 | -1.4053 | 0.1857 |
| Tb927.4.4870 | 11.2121 | 10.6967 | 15.1317 | 13.9187 | 0.0000 | 0.0000 | -1.4053 | 0.1857 |
| Tb927.8.6450 | 11.2121 | 11.3259 | 1.3756 | 0.0000 | 0.0000 | 6.8805 | -1.7210 | 0.1944 |
| Tb927.4.1550 | 11.2121 | 1.2584 | 4.1268 | 0.0000 | 0.0000 | 0.7645 | -3.6915 | 0.4477 |
| Tb927.8.3510 | 11.2121 | 1.8876 | 4.1268 | 0.0000 | 0.0000 | 0.0000 | -4.6704 | 0.5699 |
| Tb927.8.5980 | 11.2121 | 6.9214 | 1.3756 | 0.0000 | 0.0000 | 0.0000 | -4.8554 | 0.6421 |
| Tb927.11.2480 | 11.2121 | 3.1461 | 16.5074 | 1.2653 | 1.9202 | 0.0000 | -3.4296 | 0.6487 |
| Tb927.10.7930 | 11.2121 | 7.5506 | 1.3756 | 0.0000 | 0.0000 | 0.0000 | -4.9012 | 0.6613 |
| Tb927.5.292b | 11.2121 | 2.5169 | 6.8781 | 0.0000 | 0.0000 | 0.0000 | -4.9254 | 0.6967 |
| Tb927.4.1050 | 11.2121 | 13.8428 | 1.3756 | 0.0000 | 1.9202 | 0.0000 | -4.2821 | 0.7047 |
| Tb927.11.8920 | 11.2121 | 0.6292 | 12.3805 | 0.0000 | 0.0000 | 0.0000 | -5.1527 | 0.7695 |
| Tb927.11.15970 | 11.2121 | 31.4608 | 2.7512 | 0.0000 | 0.0000 | 3.0580 | -3.6936 | 0.7786 |
| Tb927.10.5270 | 11.2121 | 15.1012 | 16.5074 | 0.0000 | 0.0000 | 0.0000 | -5.9782 | 1.5886 |
| Tb927.7.5380 | 11.2121 | 40.2698 | 9.6293 | 0.0000 | 1.9202 | 0.0000 | -5.5045 | 1.6962 |
| Tb927.3.1000 | 11.2121 | 44.6744 | 45.3952 | 0.0000 | 3.8403 | 0.0000 | -5.1026 | 2.0646 |
| Tb927.4.5340 | 11.2121 | 27.0563 | 30.2635 | 0.0000 | 0.0000 | 0.0000 | -6.6547 | 2.5043 |
| Tb927.7.3430 | 11.2121 | 57.8879 | 68.7807 | 0.0000 | 1.9202 | 0.0000 | -6.6805 | 3.3848 |
| Tb927.5.2350 | 10.6220 | 0.6292 | 1.3756 | 10.1227 | 5.7605 | 0.0000 | 0.2963 | 0.0237 |
| Tb927.5.2350 | 10.6220 | 0.6292 | 1.3756 | 10.1227 | 5.7605 | 0.0000 | 0.2963 | 0.0237 |
| Tb927.9.7230 | 10.6220 | 11.3259 | 9.6293 | 20.2454 | 0.0000 | 16.0544 | 0.2210 | 0.0273 |
| Tb927.9.7230 | 10.6220 | 11.3259 | 9.6293 | 20.2454 | 0.0000 | 16.0544 | 0.2210 | 0.0273 |
| Tb927.11.4910 | 10.6220 | 1.2584 | 15.1317 | 0.0000 | 0.0000 | 3.8225 | -2.6686 | 0.3731 |
| Tb927.6.2370 | 10.6220 | 11.3259 | 15.1317 | 1.2653 | 0.0000 | 4.5870 | -2.5295 | 0.5346 |
| Tb927.11.14530 | 10.6220 | 0.6292 | 8.2537 | 0.0000 | 0.0000 | 0.0000 | -4.8431 | 0.6218 |
| Tb927.9.14040 | 10.6220 | 1.2584 | 22.0098 | 0.0000 | 0.0000 | 1.5290 | -4.0965 | 0.7357 |
| Tb927.10.1120 | 10.6220 | 1.8876 | 30.2635 | 1.2653 | 0.0000 | 2.2935 | -3.4332 | 0.7622 |
| Tb927.9.800 | 10.6220 | 8.8090 | 16.5074 | 0.0000 | 0.0000 | 1.5290 | -4.1690 | 0.8833 |
| Tb927.11.1610 | 10.6220 | 24.5394 | 2.7512 | 0.0000 | 0.0000 | 0.0000 | -5.8125 | 1.2782 |
| Tb927.3.670 | 10.6220 | 5.6629 | 24.7610 | 0.0000 | 0.0000 | 0.0000 | -5.9099 | 1.4460 |
| Tb927.11.13550 | 10.6220 | 20.1349 | 12.3805 | 0.0000 | 0.0000 | 0.0000 | -5.9923 | 1.5886 |
| Tb927.11.920 | 10.6220 | 16.9888 | 27.5123 | 0.0000 | 0.0000 | 0.7645 | -5.4013 | 1.6568 |
| Tb927.9.8680 | 10.6220 | 48.4496 | 23.3854 | 0.0000 | 0.0000 | 0.0000 | -6.9267 | 2.8553 |
| Tb927.7.1810 | 10.0319 | 4.4045 | 5.5025 | 0.0000 | 0.0000 | 16.0544 | -0.2708 | 0.0230 |
| Tb927.11.17720 | 10.0319 | 1.8876 | 5.5025 | 0.0000 | 0.0000 | 56.5728 | 1.7139 | 0.2424 |
| Tb927.10.13210 | 10.0319 | 15.1012 | 13.7561 | 0.0000 | 1.9202 | 9.9385 | -1.6473 | 0.2861 |
| Tb927.7.6970 | 10.0319 | 8.8090 | 6.8781 | 0.0000 | 3.8403 | 0.0000 | -2.9472 | 0.4376 |
| Tb927.11.4560 | 10.0319 | 1.8876 | 6.8781 | 0.0000 | 0.0000 | 0.0000 | -4.7916 | 0.6288 |
| Tb927.9.15570 | 10.0319 | 38.3822 | 9.6293 | 3.7960 | 0.0000 | 6.1160 | -2.4700 | 0.6436 |
| Tb927.10.5160 | 10.0319 | 6.9214 | 9.6293 | 0.0000 | 0.0000 | 0.0000 | -5.2914 | 0.9494 |
| Tb927.9.15460 | 10.0319 | 13.8428 | 6.8781 | 0.0000 | 0.0000 | 0.0000 | -5.5065 | 1.0990 |
| Tb927.6.440 | 10.0319 | 19.5057 | 15.1317 | 0.0000 | 0.0000 | 1.5290 | -4.4732 | 1.1093 |
| Tb927.4.1290 | 10.0319 | 54.1126 | 5.5025 | 0.0000 | 0.0000 | 1.5290 | -5.1132 | 1.5207 |
| Tb927.10.11730 | 10.0319 | 5.6629 | 30.2635 | 0.0000 | 0.0000 | 0.0000 | -6.0715 | 1.5905 |
| Tb927.10.15140 | 10.0319 | 28.3147 | 9.6293 | 0.0000 | 0.0000 | 0.0000 | -6.1483 | 1.7261 |
| Tb927.6.2450 | 10.0319 | 25.7979 | 16.5074 | 0.0000 | 0.0000 | 0.0000 | -6.2700 | 1.9255 |
| Tb927.1.3800 | 10.0319 | 45.3036 | 26.1367 | 0.0000 | 0.0000 | 0.0000 | -6.9082 | 2.8305 |
| Tb927.6.110 | 9.4418 | 14.4720 | 5.5025 | 0.0000 | 0.0000 | 22.9349 | -0.3264 | 0.0299 |
| Tb927.10.6060 | 9.4418 | 5.0337 | 1.3756 | 0.0000 | 0.0000 | 0.7645 | -3.6325 | 0.4306 |
| Tb927.10.13610 | 9.4418 | 1.8876 | 17.8830 | 3.7960 | 0.0000 | 0.0000 | -2.9316 | 0.4407 |
| Tb927.10.14770 | 9.4418 | 11.3259 | 1.3756 | 0.0000 | 0.0000 | 0.7645 | -4.1124 | 0.6089 |

| | | | | | | | | |
|---|---|---|---|---|---|---|---|---|
| Tb927.11.1720 | 9.4418 | 6.9214 | 2.7512 | 0.0000 | 0.0000 | 0.0000 | -4.8236 | 0.6482 |
| Tb927.11.9460 | 9.4418 | 71.7306 | 8.2537 | 0.0000 | 9.6009 | 0.0000 | -3.3651 | 0.8555 |
| Tb927.8.4520 | 9.4418 | 13.8428 | 6.8781 | 0.0000 | 0.0000 | 0.0000 | -5.4783 | 1.0776 |
| Tb927.4.5320 | 9.4418 | 13.2135 | 11.0049 | 0.0000 | 0.0000 | 0.0000 | -5.6330 | 1.2246 |
| Tb927.11.12860 | 9.4418 | 23.9102 | 23.3854 | 0.0000 | 0.0000 | 0.0000 | -6.3832 | 2.0875 |
| Tb927.10.7900 | 9.4418 | 38.3822 | 42.6440 | 0.0000 | 0.0000 | 0.0000 | -7.0547 | 3.0833 |
| Tb927.9.5770 | 8.8517 | 5.6629 | 19.2586 | 12.6534 | 0.0000 | 3.0580 | -1.0723 | 0.1566 |
| Tb927.9.5770 | 8.8517 | 5.6629 | 19.2586 | 12.6534 | 0.0000 | 3.0580 | -1.0723 | 0.1566 |
| Tb927.8.4600 | 8.8517 | 18.8765 | 9.6293 | 0.0000 | 15.3614 | 0.0000 | -1.3519 | 0.1715 |
| Tb927.10.3080 | 8.8517 | 10.6967 | 27.5123 | 0.0000 | 1.9202 | 18.3479 | -1.1545 | 0.1791 |
| Tb927.11.5480 | 8.8517 | 42.1575 | 55.0245 | 0.0000 | 0.0000 | 34.4024 | -1.5796 | 0.2973 |
| Tb927.8.1820 | 8.8517 | 12.5843 | 2.7512 | 1.2653 | 0.0000 | 0.7645 | -3.4334 | 0.5823 |
| Tb927.9.4500 | 8.8517 | 6.9214 | 5.5025 | 0.0000 | 0.0000 | 0.7645 | -4.0463 | 0.6197 |
| Tb927.4.4000 | 8.8517 | 1.8876 | 8.2537 | 0.0000 | 0.0000 | 0.0000 | -4.8039 | 0.6360 |
| Tb927.4.3890 | 8.8517 | 12.5843 | 2.7512 | 0.0000 | 0.0000 | 0.7645 | -4.2367 | 0.6869 |
| Tb927.11.15960 | 8.8517 | 3.7753 | 8.2537 | 0.0000 | 0.0000 | 0.0000 | -4.9419 | 0.7186 |
| Tb927.11.840 | 8.8517 | 8.1798 | 8.2537 | 0.0000 | 0.0000 | 0.0000 | -5.2204 | 0.9040 |
| Tb927.10.15660 | 8.8517 | 0.6292 | 22.0098 | 0.0000 | 0.0000 | 0.0000 | -5.5260 | 0.9738 |
| Tb927.11.7880 | 8.8517 | 23.9102 | 1.3756 | 0.0000 | 0.0000 | 0.0000 | -5.6618 | 1.0937 |
| Tb927.5.1810 | 8.8517 | 20.7641 | 28.8879 | 2.5307 | 0.0000 | 0.7645 | -4.0833 | 1.3081 |
| Tb927.11.13400 | 8.8517 | 23.9102 | 31.6391 | 0.0000 | 0.0000 | 0.7645 | -5.6253 | 1.8925 |
| Tb927.10.6600 | 8.8517 | 8.8090 | 37.1416 | 0.0000 | 0.0000 | 0.0000 | -6.3249 | 1.8998 |
| Tb927.10.5680 | 8.8517 | 36.4945 | 19.2586 | 0.0000 | 0.0000 | 0.0000 | -6.5743 | 2.3004 |
| Tb927.1.2350 | 8.2616 | 7.5506 | 1.3756 | 2.5307 | 0.0000 | 3.0580 | -1.5705 | 0.1810 |
| Tb927.4.4950 | 8.2616 | 47.8204 | 4.1268 | 20.2454 | 0.0000 | 0.0000 | -1.5751 | 0.2300 |
| Tb927.4.4950 | 8.2616 | 47.8204 | 4.1268 | 20.2454 | 0.0000 | 0.0000 | -1.5751 | 0.2300 |
| Tb927.9.10200 | 8.2616 | 9.4382 | 24.7610 | 0.0000 | 3.8403 | 1.5290 | -3.0643 | 0.7247 |
| Tb927.9.16200 | 8.2616 | 0.6292 | 24.7610 | 0.0000 | 0.0000 | 0.7645 | -4.6893 | 0.8543 |
| Tb927.3.4220 | 8.2616 | 0.6292 | 20.6342 | 0.0000 | 0.0000 | 0.0000 | -5.4328 | 0.9220 |
| Tb927.11.10510 | 8.2616 | 13.8428 | 16.5074 | 0.0000 | 0.0000 | 0.0000 | -5.8273 | 1.4146 |
| Tb927.4.2100 | 8.2616 | 16.9888 | 13.7561 | 0.0000 | 0.0000 | 0.0000 | -5.8446 | 1.4298 |
| Tb927.6.3280 | 7.6715 | 1.2584 | 1.3756 | 2.5307 | 0.0000 | 6.8805 | -0.1011 | 0.0078 |
| Tb927.11.16190 | 7.6715 | 2.5169 | 4.1268 | 3.7960 | 0.0000 | 6.8805 | -0.3787 | 0.0338 |
| Tb927.11.17320 | 7.6715 | 16.3596 | 1.3756 | 0.0000 | 3.8403 | 30.5799 | 0.4464 | 0.0496 |
| Tb927.7.4620 | 7.6715 | 7.5506 | 2.7512 | 1.2653 | 0.0000 | 2.2935 | -2.2405 | 0.2944 |
| Tb927.10.4780 | 7.6715 | 1.2584 | 6.8781 | 0.0000 | 0.0000 | 1.5290 | -3.0366 | 0.3387 |
| Tb927.8.2090 | 7.6715 | 25.7979 | 1.3756 | 0.0000 | 5.7605 | 0.0000 | -2.7482 | 0.4114 |
| Tb927.8.6350 | 7.6715 | 2.5169 | 6.8781 | 0.0000 | 0.0000 | 0.0000 | -4.6506 | 0.5749 |
| Tb927.9.10840 | 7.6715 | 3.7753 | 8.2537 | 0.0000 | 0.0000 | 0.0000 | -4.8570 | 0.6754 |
| Tb927.10.2720 | 7.6715 | 20.1349 | 6.8781 | 0.0000 | 0.0000 | 0.0000 | -5.6805 | 1.2269 |
| Tb927.6.4790 | 7.6715 | 32.7192 | 15.1317 | 0.0000 | 0.0000 | 0.0000 | -6.3565 | 1.9773 |
| Tb927.1.4410 | 7.6715 | 18.2473 | 35.7660 | 0.0000 | 0.0000 | 0.0000 | -6.4985 | 2.1794 |
| Tb927.10.3020 | 7.0813 | 45.3036 | 17.8830 | 6.3267 | 44.1640 | 0.0000 | -0.5094 | 0.0701 |
| Tb927.10.1600 | 7.0813 | 1.2584 | 1.3756 | 25.3068 | 0.0000 | 1.5290 | 1.4468 | 0.1744 |
| Tb927.10.1600 | 7.0813 | 1.2584 | 1.3756 | 25.3068 | 0.0000 | 1.5290 | 1.4468 | 0.1744 |
| Tb927.7.5030 | 7.0813 | 3.1461 | 4.1268 | 0.0000 | 1.9202 | 0.0000 | -3.3835 | 0.3898 |
| Tb927.6.240 | 7.0813 | 13.2135 | 5.5025 | 1.2653 | 0.0000 | 0.7645 | -3.5199 | 0.6421 |
| Tb927.8.3310 | 7.0813 | 25.7979 | 26.1367 | 0.0000 | 0.0000 | 5.3515 | -3.2875 | 0.8207 |
| Tb927.11.9830 | 7.0813 | 5.6629 | 12.3805 | 0.0000 | 0.0000 | 0.0000 | -5.2050 | 0.8862 |
| Tb927.10.8540 | 7.0813 | 11.9551 | 22.0098 | 0.0000 | 0.0000 | 0.0000 | -5.9118 | 1.4777 |
| Tb927.5.2190 | 6.4912 | 0.6292 | 9.6293 | 0.0000 | 5.7605 | 3.8225 | -0.8088 | 0.0786 |
| Tb927.9.5860 | 6.4912 | 5.0337 | 22.0098 | 12.6534 | 0.0000 | 3.8225 | -0.9871 | 0.1397 |
| Tb927.9.5860 | 6.4912 | 5.0337 | 22.0098 | 12.6534 | 0.0000 | 3.8225 | -0.9871 | 0.1397 |
| Tb927.9.13200 | 6.4912 | 14.4720 | 4.1268 | 1.2653 | 0.0000 | 1.5290 | -3.0541 | 0.5272 |
| Tb927.10.2680 | 6.4912 | 14.4720 | 2.7512 | 1.2653 | 0.0000 | 0.0000 | -4.1231 | 0.6554 |
| Tb927.8.8220 | 6.4912 | 7.5506 | 12.3805 | 0.0000 | 0.0000 | 0.7645 | -4.3472 | 0.7792 |
| Tb927.11.5680 | 6.4912 | 21.3934 | 1.3756 | 0.0000 | 0.0000 | 0.0000 | -5.4393 | 0.9461 |
| Tb927.10.7920 | 6.4912 | 14.4720 | 6.8781 | 0.0000 | 0.0000 | 0.0000 | -5.3619 | 0.9816 |
| Tb927.5.1360 | 6.4912 | 18.2473 | 9.6293 | 0.0000 | 0.0000 | 0.0000 | -5.6645 | 1.2253 |
| Tb927.11.16560 | 6.4912 | 32.7192 | 2.7512 | 0.0000 | 0.0000 | 0.0000 | -5.9584 | 1.3641 |
| Tb927.5.1250 | 6.4912 | 21.3934 | 34.3903 | 0.0000 | 1.9202 | 0.0000 | -5.5183 | 1.7331 |
| Tb927.11.3780 | 5.9011 | 6.2922 | 22.0098 | 7.5920 | 0.0000 | 16.8189 | -0.4288 | 0.0540 |
| Tb927.10.12040 | 5.9011 | 14.4720 | 1.3756 | 0.0000 | 26.8824 | 24.4639 | 1.2157 | 0.1912 |
| Tb927.10.6710 | 5.9011 | 25.1686 | 8.2537 | 0.0000 | 26.8824 | 65.7467 | 1.2370 | 0.2443 |
| Tb927.8.7320 | 5.9011 | 10.6967 | 8.2537 | 0.0000 | 1.9202 | 4.5870 | -1.8803 | 0.2792 |
| Tb927.10.6910 | 5.9011 | 1.2584 | 8.2537 | 1.2653 | 0.0000 | 0.0000 | -3.4738 | 0.4055 |
| Tb927.7.6330 | 5.9011 | 5.6629 | 5.5025 | 0.0000 | 0.0000 | 0.0000 | -4.6534 | 0.5823 |
| Tb927.4.4120 | 5.9011 | 17.6181 | 1.3756 | 0.0000 | 0.0000 | 0.7645 | -4.2801 | 0.6713 |
| Tb927.8.8240 | 5.9011 | 31.4608 | 17.8830 | 3.7960 | 0.0000 | 2.2935 | -3.1070 | 0.8780 |
| Tb927.8.5710 | 5.9011 | 16.3596 | 8.2537 | 0.0000 | 0.0000 | 0.0000 | -5.4933 | 1.0776 |

| | | | | | | | | |
|---|---|---|---|---|---|---|---|---|
| Tb927.9.8320 | 5.3110 | 5.0337 | 2.7512 | 8.8574 | 0.0000 | 8.4095 | 0.4151 | 0.0421 |
| Tb927.6.990 | 5.3110 | 1.2584 | 1.3756 | 7.5920 | 0.0000 | 6.1160 | 0.7912 | 0.0722 |
| Tb927.8.7430 | 5.3110 | 4.4045 | 5.5025 | 2.5307 | 0.0000 | 1.5290 | -1.8461 | 0.2180 |
| Tb927.11.15140 | 5.3110 | 39.0114 | 1.3756 | 12.6534 | 0.0000 | 0.0000 | -1.8563 | 0.2499 |
| Tb927.11.15140 | 5.3110 | 39.0114 | 1.3756 | 12.6534 | 0.0000 | 0.0000 | -1.8563 | 0.2499 |
| Tb927.1.3760 | 5.3110 | 3.7753 | 11.0049 | 1.2653 | 1.9202 | 0.0000 | -2.7779 | 0.3974 |
| Tb927.9.2990 | 5.3110 | 16.3596 | 4.1268 | 0.0000 | 0.0000 | 0.7645 | -4.3268 | 0.7350 |
| Tb927.11.4340 | 5.3110 | 11.3259 | 6.8781 | 0.0000 | 0.0000 | 0.0000 | -5.1167 | 0.8236 |
| Tb927.11.10090 | 5.3110 | 71.1014 | 17.8830 | 8.8574 | 0.0000 | 0.0000 | -3.4115 | 0.9299 |
| Tb927.10.7800 | 5.3110 | 16.9888 | 30.2635 | 0.0000 | 0.0000 | 1.5290 | -4.6966 | 1.2392 |
| Tb927.6.820 | 5.3110 | 27.0563 | 17.8830 | 0.0000 | 0.0000 | 0.0000 | -6.2099 | 1.7724 |
| Tb927.2.1700 | 4.7209 | 3.7753 | 2.7512 | 7.5920 | 0.0000 | 3.0580 | -0.0644 | 0.0057 |
| Tb927.10.13410 | 4.7209 | 1.2584 | 12.3805 | 13.9187 | 0.0000 | 19.8769 | 0.9328 | 0.1246 |
| Tb927.10.13410 | 4.7209 | 1.2584 | 12.3805 | 13.9187 | 0.0000 | 19.8769 | 0.9328 | 0.1246 |
| Tb927.11.3770 | 4.7209 | 3.7753 | 6.8781 | 0.0000 | 0.0000 | 0.7645 | -3.5706 | 0.4303 |
| Tb927.6.4990 | 4.7209 | 10.0675 | 8.2537 | 0.0000 | 0.0000 | 0.0000 | -5.0849 | 0.8069 |
| Tb927.5.2980 | 4.7209 | 14.4720 | 8.2537 | 0.0000 | 0.0000 | 0.0000 | -5.3393 | 0.9626 |
| Tb927.11.3310 | 4.7209 | 16.3596 | 52.2733 | 0.0000 | 0.0000 | 4.5870 | -3.7955 | 1.0548 |
| Tb927.7.3760 | 4.7209 | 20.7641 | 8.2537 | 0.0000 | 0.0000 | 0.0000 | -5.6389 | 1.1728 |
| Tb927.11.16160 | 4.7209 | 26.4271 | 5.5025 | 0.0000 | 0.0000 | 0.0000 | -5.7611 | 1.2390 |
| Tb927.11.14310 | 4.7209 | 7.5506 | 31.6391 | 0.0000 | 0.0000 | 0.0000 | -6.0039 | 1.4824 |
| Tb927.7.3320 | 4.7209 | 22.0226 | 23.3854 | 0.0000 | 0.0000 | 0.0000 | -6.2028 | 1.7570 |
| Tb927.1.280 | 4.1308 | 7.5506 | 1.3756 | 0.0000 | 9.6009 | 2.2935 | -0.1957 | 0.0164 |
| Tb927.7.2560 | 4.1308 | 13.8428 | 2.7512 | 24.0415 | 0.0000 | 1.5290 | 0.2956 | 0.0284 |
| Tb927.7.2560 | 4.1308 | 13.8428 | 2.7512 | 24.0415 | 0.0000 | 1.5290 | 0.2956 | 0.0284 |
| Tb927.10.13790 | 4.1308 | 10.6967 | 4.1268 | 5.0614 | 0.0000 | 6.1160 | -0.7235 | 0.0793 |
| Tb927.5.4510 | 4.1308 | 6.2922 | 11.0049 | 0.0000 | 5.7605 | 0.0000 | -2.0123 | 0.2323 |
| Tb927.10.360 | 4.1308 | 1.8876 | 27.5123 | 0.0000 | 7.6807 | 0.7645 | -2.0652 | 0.3077 |
| Tb927.11.13940 | 4.1308 | 18.2473 | 11.0049 | 1.2653 | 0.0000 | 0.7645 | -3.8831 | 0.8287 |
| Tb927.11.6900 | 4.1308 | 3.1461 | 1.3756 | 0.0000 | 63.3657 | 55.0438 | 3.7322 | 1.3794 |
| Tb927.9.5520 | 4.1308 | 41.5283 | 9.6293 | 0.0000 | 0.0000 | 0.0000 | -6.3529 | 1.8139 |
| Tb927.9.3850 | 4.1308 | 28.3147 | 28.8879 | 0.0000 | 0.0000 | 0.0000 | -6.4940 | 2.0838 |
| Tb927.10.1140 | 4.1308 | 48.4496 | 17.8830 | 0.0000 | 0.0000 | 0.0000 | -6.7005 | 2.2731 |
| Tb927.10.5780 | 3.5407 | 8.8090 | 1.3756 | 0.0000 | 3.8403 | 3.0580 | -1.0216 | 0.0966 |
| Tb927.9.15480 | 3.5407 | 0.6292 | 26.1367 | 1.2653 | 0.0000 | 5.3515 | -2.0854 | 0.2927 |
| Tb927.3.1630 | 3.5407 | 1.8876 | 9.6293 | 1.2653 | 0.0000 | 0.0000 | -3.4343 | 0.3950 |
| Tb927.11.15420 | 3.5407 | 17.6181 | 9.6293 | 1.2653 | 0.0000 | 0.0000 | -4.4967 | 0.8687 |
| Tb927.8.5080 | 3.5407 | 30.8316 | 16.5074 | 0.0000 | 0.0000 | 2.2935 | -4.2025 | 1.0114 |
| Tb927.9.10510 | 3.5407 | 63.5508 | 8.2537 | 3.7960 | 0.0000 | 0.0000 | -4.3208 | 1.1553 |
| Tb927.7.5680 | 3.5407 | 30.2024 | 9.6293 | 0.0000 | 0.0000 | 0.0000 | -6.0016 | 1.4597 |
| Tb927.7.2540 | 3.5407 | 19.5057 | 59.1514 | 0.0000 | 0.0000 | 0.0000 | -6.9109 | 2.5134 |
| Tb927.1.4230 | 2.9506 | 1.2584 | 12.3805 | 1.2653 | 0.0000 | 0.0000 | -3.5706 | 0.4284 |
| Tb927.10.3090 | 2.9506 | 9.4382 | 13.7561 | 0.0000 | 0.0000 | 0.0000 | -5.2612 | 0.9031 |
| Tb927.7.6420 | 2.9506 | 37.7530 | 1.3756 | 1.2653 | 0.0000 | 0.0000 | -4.9545 | 1.0005 |
| Tb927.11.6120 | 2.3604 | 3.1461 | 5.5025 | 6.3267 | 0.0000 | 3.0580 | -0.1873 | 0.0151 |
| Tb927.11.18780 | 2.3604 | 5.6629 | 2.7512 | 8.8574 | 9.6009 | 0.0000 | 0.7442 | 0.0750 |
| Tb927.6.2700 | 2.3604 | 1.2584 | 9.6293 | 1.2653 | 0.0000 | 3.0580 | -1.5028 | 0.1468 |
| Tb927.10.15150 | 2.3604 | 22.0226 | 13.7561 | 0.0000 | 0.0000 | 9.9385 | -1.8579 | 0.2631 |
| Tb927.10.5670 | 2.3604 | 0.6292 | 15.1317 | 0.0000 | 1.9202 | 0.0000 | -3.6957 | 0.4500 |
| Tb927.8.6780 | 2.3604 | 7.5506 | 6.8781 | 0.0000 | 0.0000 | 0.0000 | -4.6261 | 0.5641 |
| Tb927.10.1510 | 2.3604 | 16.9888 | 13.7561 | 0.0000 | 1.9202 | 1.5290 | -3.2826 | 0.6482 |
| Tb927.4.4900 | 2.3604 | 33.3485 | 15.1317 | 0.0000 | 1.9202 | 3.0580 | -3.3073 | 0.7999 |
| Tb927.9.2910 | 2.3604 | 13.2135 | 12.3805 | 0.0000 | 0.0000 | 0.0000 | -5.3607 | 0.9534 |
| Tb927.4.340 | 2.3604 | 19.5057 | 23.3854 | 0.0000 | 0.0000 | 0.0000 | -6.0538 | 1.5089 |
| Tb927.11.15110 | 1.7703 | 0.6292 | 16.5074 | 0.0000 | 17.2815 | 3.0580 | 0.1072 | 0.0092 |
| Tb927.10.14510 | 1.7703 | 7.5506 | 12.3805 | 17.7148 | 0.0000 | 10.7030 | 0.4266 | 0.0498 |
| Tb927.10.14510 | 1.7703 | 7.5506 | 12.3805 | 17.7148 | 0.0000 | 10.7030 | 0.4266 | 0.0498 |
| Tb927.9.10300 | 1.7703 | 8.1798 | 11.0049 | 0.0000 | 0.0000 | 0.0000 | -4.9419 | 0.6984 |
| Tb927.10.2660 | 1.7703 | 0.6292 | 22.0098 | 0.0000 | 0.0000 | 0.0000 | -5.1522 | 0.7255 |
| Tb927.10.2770 | 1.7703 | 15.1012 | 6.8781 | 0.0000 | 0.0000 | 0.0000 | -5.1307 | 0.7920 |
| Tb927.10.1810 | 1.7703 | 18.2473 | 11.0049 | 1.2653 | 0.0000 | 0.0000 | -4.5043 | 0.8395 |
| Tb927.1.4730 | 1.7703 | 16.3596 | 8.2537 | 0.0000 | 0.0000 | 0.0000 | -5.2817 | 0.8829 |
| Tb927.7.7440 | 1.7703 | 23.2810 | 11.0049 | 0.0000 | 0.0000 | 0.7645 | -4.8016 | 0.9787 |
| Tb927.7.670 | 1.7703 | 22.0226 | 44.0196 | 0.0000 | 0.0000 | 0.0000 | -6.6350 | 2.0782 |
| Tb927.11.19410 | 1.1802 | 2.5169 | 24.7610 | 2.5307 | 23.0421 | 0.0000 | -0.1653 | 0.0151 |
| Tb927.9.6730 | 1.1802 | 13.2135 | 5.5025 | 7.5920 | 15.3614 | 0.0000 | 0.1727 | 0.0165 |
| Tb927.3.1760 | 1.1802 | 7.5506 | 12.3805 | 0.0000 | 13.4412 | 0.0000 | -0.6951 | 0.0606 |
| Tb927.3.3650 | 1.1802 | 10.6967 | 41.2684 | 0.0000 | 34.5631 | 68.8047 | 0.9837 | 0.1638 |
| Tb927.1.4370 | 1.1802 | 16.9888 | 1.3756 | 2.5307 | 0.0000 | 0.7645 | -2.5406 | 0.3168 |
| Tb927.6.3810 | 1.1802 | 0.6292 | 1.3756 | 0.0000 | 11.5210 | 10.7030 | 2.8254 | 0.4162 |

| | | | | | | | | |
|---|---|---|---|---|---|---|---|---|
| Tb927.10.14100 | 1.1802 | 6.2922 | 8.2537 | 0.0000 | 0.0000 | 0.7645 | -3.5997 | 0.4247 |
| Tb927.11.1930 | 1.1802 | 10.0675 | 5.5025 | 0.0000 | 0.0000 | 0.0000 | -4.6257 | 0.5468 |
| Tb927.9.14280 | 1.1802 | 1.2584 | 1.3756 | 0.0000 | 28.8026 | 14.5254 | 3.5040 | 0.7771 |
| Tb927.8.5720 | 0.5901 | 1.2584 | 15.1317 | 3.7960 | 3.8403 | 0.0000 | -1.1643 | 0.1108 |
| Tb927.11.1160 | 0.5901 | 0.6292 | 4.1268 | 10.1227 | 0.0000 | 2.2935 | 1.2921 | 0.1159 |
| Tb927.11.1160 | 0.5901 | 0.6292 | 4.1268 | 10.1227 | 0.0000 | 2.2935 | 1.2921 | 0.1159 |
| Tb927.8.7790 | 0.5901 | 18.8765 | 4.1268 | 0.0000 | 9.6009 | 0.0000 | -1.3737 | 0.1345 |
| Tb927.9.15640 | 0.5901 | 16.3596 | 1.3756 | 5.0614 | 1.9202 | 0.0000 | -1.4267 | 0.1429 |
| Tb927.10.11190 | 0.5901 | 11.9551 | 11.0049 | 0.0000 | 7.6807 | 0.0000 | -1.7009 | 0.1781 |
| Tb927.11.4490 | 0.5901 | 46.5620 | 2.7512 | 0.0000 | 17.2815 | 0.0000 | -1.5853 | 0.1886 |
| Tb927.11.10980 | 0.5901 | 31.4608 | 19.2586 | 17.7148 | 0.0000 | 0.0000 | -1.5295 | 0.1977 |
| Tb927.11.10980 | 0.5901 | 31.4608 | 19.2586 | 17.7148 | 0.0000 | 0.0000 | -1.5295 | 0.1977 |
| Tb927.10.7000 | 0.5901 | 3.1461 | 1.3756 | 1.2653 | 0.0000 | 22.1704 | 2.2175 | 0.2830 |
| Tb927.2.5610 | 0.5901 | 19.5057 | 1.3756 | 0.0000 | 0.0000 | 3.0580 | -2.6847 | 0.3012 |
| Tb927.4.4020 | 0.5901 | 1.2584 | 1.3756 | 0.0000 | 0.0000 | 20.6414 | 2.7246 | 0.3036 |
| Tb927.5.2140 | 0.5901 | 1.2584 | 2.7512 | 0.0000 | 21.1219 | 4.5870 | 2.5183 | 0.3702 |
| Tb927.5.3330 | 0.5901 | 0.6292 | 23.3854 | 1.2653 | 1.9202 | 0.0000 | -3.0380 | 0.4030 |
| Tb927.5.4480 | 0.5901 | 15.7304 | 6.8781 | 1.2653 | 1.9202 | 0.0000 | -2.9910 | 0.4277 |
| Tb927.3.3250 | 0.5901 | 1.2584 | 15.1317 | 0.0000 | 0.0000 | 0.0000 | -4.6271 | 0.5128 |
| Tb927.3.5650 | 0.5901 | 19.5057 | 1.3756 | 0.0000 | 1.9202 | 0.0000 | -3.9720 | 0.5178 |
| Tb927.7.650 | 0.5901 | 0.6292 | 16.5074 | 0.0000 | 0.0000 | 0.0000 | -4.6888 | 0.5192 |
| Tb927.11.8880 | 0.5901 | 21.3934 | 4.1268 | 0.0000 | 1.9202 | 0.0000 | -4.2554 | 0.6461 |
| Tb927.9.12880 | 0.5901 | 28.3147 | 2.7512 | 0.0000 | 0.0000 | 0.7645 | -4.6232 | 0.7714 |
| Tb927.9.8670 | 0.5901 | 31.4608 | 5.5025 | 1.2653 | 0.0000 | 0.0000 | -4.7850 | 0.9032 |
| Tb927.1.860 | 0.5901 | 31.4608 | 6.8781 | 0.0000 | 1.9202 | 0.0000 | -4.8365 | 0.9344 |
| Tb927.9.4660 | 0.5901 | 32.0900 | 4.1268 | 0.0000 | 0.0000 | 0.0000 | -5.7670 | 1.0729 |
| Tb927.11.12170 | 0.5901 | 20.1349 | 24.7610 | 0.0000 | 0.0000 | 0.0000 | -6.0613 | 1.3745 |
