## Supplementary material for "Forward genetic analysis of anti-trypanosomal nitroaromatic drugs reveals novel genes and pathways of survival": List of all analyzable ORFs from BENZ+Dox TbIEL screening

| GENE ID | Benz-Dox-R1 | Benz-Dox-R2 | Benz-Dox-R3 | TbIEL_R1_2024 | TbIEL_R2_2024 | TbIEL_R3_2024 | log2FC | -log10(pAdj) |
|---|---|---|---|---|---|---|---|---|
| Tb927.7.5790 | 5018.302 | 6532.301 | 2780.258 | 0.322 | 2.979 | 0.998 | 12.158 | 31.329 |
| Tb927.10.2520 | 888184.901 | 974858.734 | 1119023.084 | 175.018 | 564.076 | 278.229 | 11.489 | 42.794 |
| Tb927.11.4470 | 8255.516 | 15968.274 | 11102.730 | 0.967 | 6.621 | 10.650 | 11.361 | 23.881 |
| Tb927.11.10590 | 464933.412 | 538985.834 | 288692.612 | 228.522 | 228.742 | 244.615 | 11.170 | 85.923 |
| Tb927.11.16210 | 25719.108 | 44663.605 | 9470.514 | 43.513 | 3.972 | 22.631 | 10.900 | 17.452 |
| Tb927.6.660 | 8592.881 | 13279.406 | 5447.376 | 20.306 | 2.317 | 15.309 | 10.036 | 18.322 |
| Tb927.10.8560 | 9895.209 | 11495.777 | 8.319 | 19.339 | 0.662 | 14.644 | 9.959 | 4.162 |
| Tb927.11.5360 | 52420.544 | 80343.856 | 31700.932 | 124.092 | 54.951 | 70.556 | 9.915 | 39.004 |
| Tb927.10.4540 | 5010.860 | 13214.198 | 3254.449 | 0.645 | 22.179 | 20.634 | 9.834 | 10.708 |
| Tb927.1.2420 | 177446.468 | 221764.539 | 94567.042 | 231.101 | 161.543 | 422.668 | 9.672 | 31.356 |
| Tb927.11.14120 | 54154.500 | 224859.999 | 72902.326 | 348.102 | 198.949 | 338.800 | 9.573 | 49.913 |
| Tb927.4.4320 | 7615.515 | 15749.636 | 7866.583 | 18.050 | 16.552 | 30.618 | 9.501 | 48.249 |
| Tb927.11.10050 | 13817.075 | 10187.782 | 9061.212 | 31.265 | 13.572 | 11.316 | 9.088 | 27.052 |
| Tb927.3.4240 | 558.140 | 1933.224 | 1291.131 | 0.645 | 8.607 | 1.664 | 9.055 | 10.558 |
| Tb927.2.3480 | 719.381 | 1004.969 | 765.361 | 0.322 | 5.628 | 0.333 | 8.908 | 8.479 |
| Tb927.3.1690 | 95739.679 | 60336.525 | 46683.711 | 113.133 | 103.613 | 169.067 | 8.874 | 34.151 |
| Tb927.3.1530 | 5551.636 | 6279.141 | 3507.351 | 23.851 | 1.986 | 18.637 | 8.726 | 11.769 |
| Tb927.3.1450 | 5427.605 | 6566.823 | 3380.900 | 29.008 | 2.648 | 17.306 | 8.652 | 12.082 |
| Tb927.2.6130 | 90934.710 | 105498.779 | 53239.196 | 299.754 | 287.666 | 363.428 | 8.379 | 42.348 |
| Tb927.6.1760 | 10475.675 | 21836.989 | 12470.397 | 99.918 | 35.420 | 65.896 | 8.347 | 26.356 |
| Tb927.8.4490 | 13955.990 | 24637.095 | 9748.373 | 35.777 | 107.916 | 88.860 | 8.312 | 23.104 |
| Tb927.7.1280 | 17706.693 | 42576.950 | 21563.222 | 156.646 | 90.702 | 169.067 | 8.261 | 37.001 |
| Tb927.4.720 | 10845.288 | 23597.603 | 5076.342 | 96.373 | 63.889 | 73.218 | 8.244 | 29.934 |
| Tb927.7.1260 | 17485.918 | 42588.458 | 21691.337 | 154.067 | 107.254 | 168.402 | 8.216 | 44.099 |
| Tb927.5.2630 | 11480.327 | 22385.503 | 7874.902 | 58.984 | 50.979 | 120.810 | 8.185 | 25.398 |
| Tb927.2.5660 | 23213.678 | 25933.582 | 23430.038 | 109.910 | 71.503 | 102.505 | 8.098 | 45.892 |
| Tb927.5.2580 | 44695.881 | 63366.777 | 25551.420 | 217.886 | 228.411 | 259.259 | 8.074 | 39.356 |
| Tb927.11.10890 | 4425.433 | 2669.690 | 4.991 | 18.050 | 4.634 | 9.319 | 7.967 | 3.178 |
| Tb927.11.15080 | 64424.283 | 41464.580 | 41803.700 | 230.779 | 237.349 | 88.527 | 7.804 | 20.820 |
| Tb927.3.780 | 19066.075 | 19140.449 | 17075.876 | 145.042 | 43.365 | 75.548 | 7.765 | 19.348 |
| Tb927.11.470 | 582.947 | 6992.593 | 1402.608 | 32.554 | 42.372 | 25.626 | 7.705 | 22.014 |
| Tb927.10.12100 | 652.404 | 617.558 | 151.408 | 0.645 | 0.662 | 7.655 | 7.693 | 5.315 |
| Tb927.11.2020 | 4576.751 | 15335.374 | 12972.874 | 18.694 | 14.234 | 192.031 | 7.676 | 5.803 |
| Tb927.6.3290 | 18140.802 | 14809.874 | 1820.229 | 107.654 | 78.123 | 37.607 | 7.636 | 8.307 |
| Tb927.9.2310 | 4571.790 | 7107.666 | 3909.998 | 20.628 | 29.793 | 56.910 | 7.634 | 21.406 |
| Tb927.2.3340 | 37.209 | 65.208 | 1.664 | 0.322 | 0.331 | 0.333 | 7.632 | 2.586 |
| Tb927.10.11590 | 42.171 | 207.131 | 6.655 | 1.934 | 0.331 | 0.998 | 7.570 | 5.042 |
| Tb927.8.1550 | 5826.986 | 12615.819 | 6563.805 | 44.157 | 81.434 | 74.882 | 7.561 | 31.660 |
| Tb927.5.3280 | 45946.116 | 204564.986 | 62699.727 | 1084.595 | 1070.884 | 1270.666 | 7.485 | 43.933 |
| Tb927.7.7240 | 3410.858 | 3797.404 | 1307.769 | 15.471 | 21.517 | 28.622 | 7.440 | 18.119 |
| Tb927.1.1660 | 20286.542 | 46949.718 | 19887.747 | 321.027 | 182.729 | 339.466 | 7.384 | 30.281 |
| Tb927.8.2890 | 12212.111 | 27866.806 | 4048.096 | 136.662 | 179.419 | 191.033 | 7.365 | 18.324 |
| Tb927.8.7180 | 3395.974 | 5324.037 | 3031.496 | 25.463 | 48.993 | 24.628 | 7.333 | 24.795 |
| Tb927.1.345 | 13983.277 | 14123.273 | 5746.865 | 156.968 | 32.110 | 75.215 | 7.325 | 10.992 |
| Tb927.10.14880 | 347.287 | 448.784 | 249.574 | 2.579 | 2.317 | 3.661 | 7.299 | 18.121 |
| Tb927.1.305 | 13993.199 | 13923.814 | 5670.329 | 165.348 | 39.062 | 62.901 | 7.288 | 11.118 |
| Tb927.9.3030 | 4529.619 | 13275.570 | 1532.386 | 69.620 | 106.261 | 88.527 | 7.235 | 17.433 |
| Tb927.10.6540 | 6700.165 | 24146.117 | 5864.997 | 189.844 | 133.736 | 167.403 | 7.205 | 39.410 |
| Tb927.10.13710 | 12127.770 | 35714.773 | 4068.062 | 360.350 | 164.522 | 220.985 | 7.166 | 14.594 |
| Tb927.3.3550 | 4.961 | 61.372 | 1.664 | 0.322 | 0.662 | 0.333 | 7.128 | 2.838 |
| Tb927.4.2870 | 61412.806 | 33006.726 | 24669.591 | 308.779 | 214.508 | 280.558 | 6.945 | 19.087 |
| Tb927.5.2850 | 77956.086 | 147423.650 | 60288.839 | 1465.895 | 1135.435 | 1019.728 | 6.932 | 33.940 |
| Tb927.4.2470 | 14.884 | 76.715 | 6.655 | 0.645 | 0.993 | 0.333 | 6.867 | 3.626 |
| Tb927.7.530 | 176.124 | 859.211 | 104.821 | 5.157 | 8.276 | 8.986 | 6.846 | 16.610 |
| Tb927.4.2420 | 4.961 | 88.223 | 3.328 | 0.645 | 0.662 | 0.998 | 6.844 | 3.980 |
| Tb927.11.9160 | 25084.069 | 18588.099 | 8237.617 | 189.200 | 95.668 | 208.006 | 6.822 | 12.952 |
| Tb927.10.11130 | 7799.081 | 12830.622 | 9606.948 | 110.232 | 88.716 | 142.110 | 6.818 | 29.985 |
| Tb927.8.920 | 7.442 | 72.879 | 1.664 | 0.645 | 0.331 | 0.998 | 6.792 | 2.889 |
| Tb927.10.7690 | 19.845 | 2500.916 | 6028.052 | 31.265 | 13.572 | 25.626 | 6.734 | 2.723 |
| Tb927.11.14540 | 7.442 | 46.029 | 8.319 | 0.322 | 0.662 | 0.333 | 6.713 | 2.617 |
| Tb927.6.4670 | 4.961 | 80.551 | 1.664 | 0.322 | 0.662 | 1.331 | 6.708 | 2.996 |
| Tb927.5.4500 | 7047.452 | 5780.492 | 430.932 | 26.752 | 66.206 | 73.551 | 6.703 | 5.213 |
| Tb927.10.3480 | 3651.478 | 4138.786 | 124.787 | 64.141 | 28.800 | 27.290 | 6.690 | 4.328 |
| Tb927.11.20060 | 27.287 | 268.503 | 34.940 | 4.190 | 1.655 | 1.997 | 6.680 | 8.510 |
| Tb927.11.10500 | 364.652 | 3482.871 | 211.306 | 22.562 | 31.448 | 53.250 | 6.606 | 15.361 |
| Tb927.10.1990 | 8766.525 | 18653.307 | 6771.784 | 185.977 | 147.309 | 251.604 | 6.580 | 25.484 |
| Tb927.11.16870 | 1743.879 | 8346.617 | 48.251 | 56.405 | 118.840 | 98.512 | 6.515 | 4.032 |
| Tb927.5.2950 | 7.442 | 49.865 | 4.991 | 0.322 | 0.993 | 0.333 | 6.506 | 2.418 |
| Tb927.10.630 | 565.582 | 11027.814 | 1855.169 | 90.893 | 108.578 | 168.069 | 6.492 | 11.896 |
| Tb927.3.2750 | 17.364 | 69.044 | 3.328 | 0.645 | 1.324 | 0.333 | 6.492 | 2.586 |
| Tb927.6.3920 | 2493.027 | 2842.299 | 267.876 | 39.645 | 12.248 | 46.593 | 6.436 | 5.336 |
| Tb927.9.8320 | 9.922 | 122.744 | 4.991 | 1.289 | 1.986 | 0.998 | 6.429 | 4.688 |
| Tb927.5.3040 | 25642.209 | 22726.886 | 23438.357 | 291.696 | 241.652 | 260.590 | 6.424 | 37.352 |
| Tb927.2.4440 | 9.922 | 149.595 | 3.328 | 1.934 | 1.986 | 1.331 | 6.417 | 5.133 |
| Tb927.10.8860 | 7.442 | 46.029 | 6.655 | 0.322 | 0.331 | 0.998 | 6.388 | 2.316 |
| Tb927.11.16610 | 17.364 | 72.879 | 21.630 | 1.289 | 0.993 | 0.333 | 6.383 | 3.646 |
| Tb927.9.10520 | 5258.923 | 16386.372 | 13225.776 | 81.546 | 167.502 | 344.791 | 6.371 | 8.743 |
| Tb927.6.600 | 18808.090 | 9907.771 | 10745.007 | 166.960 | 105.599 | 87.529 | 6.367 | 17.577 |
| Tb927.10.9330 | 33972.144 | 28073.937 | 10946.330 | 339.399 | 337.651 | 375.076 | 6.323 | 13.746 |
| Tb927.11.17720 | 9.922 | 34.522 | 9.983 | 0.322 | 0.331 | 0.666 | 6.297 | 2.152 |

| | | | | | | | | |
|---|---|---|---|---|---|---|---|---|
| Tb927.7.6760 | 4.961 | 34.522 | 1.664 | 0.322 | 0.331 | 0.666 | 6.297 | 1.733 |
| Tb927.3.4470 | 9.922 | 76.715 | 1.664 | 0.645 | 1.986 | 0.333 | 6.280 | 2.254 |
| Tb927.10.13450 | 13903.897 | 32983.711 | 6522.209 | 466.070 | 404.520 | 413.349 | 6.268 | 19.203 |
| Tb927.6.4650 | 37288.738 | 31019.802 | 19940.989 | 416.433 | 393.264 | 402.034 | 6.263 | 22.483 |
| Tb927.9.6310 | 7.442 | 107.401 | 4.991 | 1.612 | 0.662 | 1.997 | 6.237 | 3.890 |
| Tb927.11.1080 | 7233.499 | 3371.634 | 4560.555 | 47.381 | 48.993 | 38.606 | 6.228 | 23.505 |
| Tb927.7.7090 | 2659.229 | 4127.279 | 3349.288 | 115.712 | 11.255 | 39.604 | 6.216 | 5.856 |
| Tb927.9.4080 | 2.481 | 138.087 | 3.328 | 1.289 | 0.993 | 3.328 | 6.208 | 3.906 |
| Tb927.10.16400 | 37.209 | 322.204 | 29.949 | 6.446 | 4.303 | 2.330 | 6.206 | 8.301 |
| Tb927.2.4680 | 103873.645 | 36316.988 | 7986.379 | 479.285 | 509.456 | 511.195 | 6.183 | 5.473 |
| Tb927.9.7390 | 2.481 | 30.686 | 9.983 | 0.322 | 0.662 | 0.333 | 6.128 | 1.632 |
| Tb927.3.580 | 2.481 | 53.701 | 1.664 | 0.645 | 0.662 | 0.998 | 6.128 | 2.306 |
| Tb927.7.7320 | 52.093 | 5465.960 | 2660.462 | 47.058 | 78.785 | 110.160 | 6.119 | 3.165 |
| Tb927.2.5180 | 372.094 | 3931.655 | 314.464 | 51.893 | 88.054 | 33.281 | 6.089 | 13.645 |
| Tb927.7.7330 | 4398.146 | 5354.723 | 1717.071 | 99.918 | 58.923 | 77.877 | 6.084 | 12.966 |
| Tb927.7.320 | 4.961 | 65.208 | 4.991 | 0.645 | 0.993 | 1.331 | 6.044 | 2.827 |
| Tb927.4.3920 | 14.884 | 111.237 | 9.983 | 2.256 | 2.317 | 0.666 | 5.992 | 3.825 |
| Tb927.10.4600 | 1773.646 | 2236.249 | 2109.735 | 28.686 | 52.303 | 24.628 | 5.989 | 15.509 |
| Tb927.2.100 | 37.209 | 180.281 | 9.983 | 3.223 | 4.634 | 0.666 | 5.987 | 3.432 |
| Tb927.8.840 | 4961.248 | 8158.664 | 5503.946 | 120.224 | 137.047 | 130.128 | 5.981 | 32.162 |
| Tb927.9.11130 | 34329.354 | 27671.182 | 16796.352 | 431.904 | 447.885 | 441.305 | 5.974 | 18.528 |
| Tb927.9.1680 | 11780.483 | 7514.256 | 2888.407 | 188.555 | 112.881 | 61.903 | 5.955 | 7.246 |
| Tb927.11.6930 | 1215.506 | 8994.860 | 5845.031 | 205.960 | 111.226 | 122.141 | 5.941 | 7.697 |
| Tb927.11.5350 | 2.481 | 46.029 | 1.664 | 0.967 | 0.662 | 0.666 | 5.910 | 1.997 |
| Tb927.10.5790 | 153.799 | 180.281 | 24.957 | 0.967 | 2.979 | 5.658 | 5.817 | 3.228 |
| Tb927.8.5570 | 2.481 | 30.686 | 1.664 | 0.967 | 0.331 | 0.333 | 5.816 | 1.405 |
| Tb927.7.2860 | 12.403 | 61.372 | 3.328 | 0.645 | 2.317 | 0.333 | 5.805 | 1.896 |
| Tb927.9.7710 | 2.481 | 30.686 | 1.664 | 0.322 | 0.331 | 0.998 | 5.803 | 1.394 |
| Tb927.11.13610 | 11316.606 | 5776.657 | 4971.521 | 111.521 | 83.751 | 118.480 | 5.787 | 14.031 |
| Tb927.11.16190 | 12.403 | 42.193 | 3.328 | 0.645 | 0.993 | 0.666 | 5.781 | 1.949 |
| Tb927.9.12680 | 791.319 | 3977.684 | 841.897 | 94.439 | 76.468 | 50.587 | 5.751 | 17.755 |
| Tb927.8.3960 | 39.690 | 207.131 | 14.974 | 4.835 | 2.979 | 3.994 | 5.717 | 5.646 |
| Tb927.10.13240 | 116.589 | 4974.982 | 1830.212 | 111.521 | 99.971 | 75.215 | 5.702 | 4.112 |
| Tb927.5.645 | 4.961 | 3068.609 | 28.285 | 115.389 | 41.710 | 23.297 | 5.673 | 4.856 |
| Tb927.8.130 | 2.481 | 61.372 | 3.328 | 0.967 | 1.655 | 0.998 | 5.669 | 2.361 |
| Tb927.11.3780 | 2.481 | 88.223 | 9.983 | 3.868 | 0.993 | 0.333 | 5.669 | 1.863 |
| Tb927.11.4540 | 1587.599 | 4338.246 | 362.715 | 87.025 | 65.544 | 103.504 | 5.667 | 7.713 |
| Tb927.8.520 | 233.179 | 280.011 | 88.183 | 0.645 | 6.621 | 9.319 | 5.664 | 3.389 |
| Tb927.8.6860 | 12993.508 | 8170.172 | 29754.252 | 69.620 | 221.791 | 192.364 | 5.663 | 8.304 |
| Tb927.11.2470 | 4.961 | 38.358 | 1.664 | 1.289 | 0.662 | 0.333 | 5.652 | 1.551 |
| Tb927.2.2440 | 18071.345 | 20954.764 | 7678.570 | 427.392 | 371.747 | 468.263 | 5.632 | 13.687 |
| Tb927.7.1520 | 15489.016 | 23612.947 | 5899.937 | 506.681 | 486.615 | 447.961 | 5.619 | 12.528 |
| Tb927.10.12170 | 38338.042 | 23601.439 | 10818.215 | 497.334 | 448.878 | 497.217 | 5.616 | 9.646 |
| Tb927.11.4390 | 57.054 | 9911.607 | 1870.144 | 238.836 | 169.819 | 208.339 | 5.591 | 3.119 |
| Tb927.11.7240 | 146.357 | 2194.055 | 282.851 | 21.918 | 65.875 | 49.589 | 5.582 | 8.572 |
| Tb927.11.1070 | 26232.598 | 44126.598 | 15187.430 | 950.189 | 803.412 | 1022.391 | 5.576 | 18.371 |
| Tb927.4.3700 | 20544.527 | 18200.687 | 6906.554 | 361.639 | 376.382 | 418.674 | 5.561 | 10.906 |
| Tb927.10.9220 | 458.915 | 46.029 | 700.472 | 0.322 | 1.655 | 0.998 | 5.541 | 5.503 |
| Tb927.7.6190 | 178.605 | 1254.294 | 43.260 | 41.901 | 35.089 | 3.994 | 5.538 | 3.416 |
| Tb927.4.2030 | 4028.533 | 2389.679 | 2296.084 | 40.290 | 60.579 | 56.578 | 5.509 | 14.954 |
| Tb927.11.6240 | 8129.004 | 4741.001 | 4018.147 | 68.009 | 115.530 | 131.793 | 5.495 | 11.625 |
| Tb927.11.5450 | 32.248 | 34.522 | 9.983 | 0.645 | 0.662 | 0.998 | 5.490 | 2.002 |
| Tb927.7.6050 | 29.767 | 34.522 | 61.562 | 0.322 | 1.655 | 0.333 | 5.488 | 2.124 |
| Tb927.11.18330 | 7.442 | 145.759 | 43.260 | 2.901 | 3.972 | 2.995 | 5.470 | 3.379 |
| Tb927.7.710 | 27237.250 | 22688.528 | 12350.602 | 471.871 | 536.270 | 533.161 | 5.465 | 14.041 |
| Tb927.3.1590 | 14754.751 | 28384.634 | 10848.164 | 569.533 | 720.985 | 645.317 | 5.459 | 22.438 |
| Tb927.7.2310 | 377.055 | 12220.735 | 1946.680 | 292.019 | 287.335 | 255.265 | 5.457 | 6.871 |
| Tb927.9.13200 | 2.481 | 19.179 | 1.664 | 0.645 | 0.331 | 0.333 | 5.456 | 1.062 |
| Tb927.10.2050 | 11544.824 | 7333.976 | 5595.457 | 120.546 | 198.618 | 189.701 | 5.434 | 12.342 |
| Tb927.7.4830 | 2264.810 | 5761.313 | 2101.416 | 139.563 | 136.385 | 130.461 | 5.410 | 26.571 |
| Tb927.11.1130 | 22.326 | 88.223 | 19.966 | 2.579 | 1.986 | 1.664 | 5.408 | 3.872 |
| Tb927.11.14190 | 7885.903 | 16244.449 | 5182.827 | 375.176 | 428.023 | 345.123 | 5.407 | 19.749 |
| Tb927.10.7320 | 6586.056 | 1331.009 | 2758.628 | 61.240 | 20.855 | 11.981 | 5.407 | 5.324 |
| Tb927.11.19450 | 7.442 | 65.208 | 4.991 | 0.967 | 1.986 | 1.664 | 5.406 | 2.467 |
| Tb927.4.4630 | 43760.686 | 20609.545 | 32589.416 | 405.152 | 411.471 | 647.647 | 5.400 | 16.780 |
| Tb927.3.1300 | 2.481 | 23.015 | 6.655 | 0.322 | 0.662 | 0.666 | 5.389 | 1.229 |
| Tb927.11.6000 | 2.481 | 26.850 | 3.328 | 0.967 | 0.662 | 0.333 | 5.358 | 1.270 |
| Tb927.5.640 | 7.442 | 53.701 | 1.664 | 0.967 | 2.317 | 0.666 | 5.350 | 1.686 |
| Tb927.5.1730 | 44.651 | 115.073 | 34.940 | 1.612 | 0.662 | 6.323 | 5.329 | 2.516 |
| Tb927.5.3860 | 2671.632 | 2282.278 | 281.187 | 38.033 | 81.765 | 50.920 | 5.326 | 4.083 |
| Tb927.4.5700 | 7.442 | 30.686 | 1.664 | 0.645 | 0.993 | 0.666 | 5.321 | 1.359 |
| Tb927.11.6120 | 2.481 | 30.686 | 1.664 | 0.645 | 0.662 | 0.998 | 5.320 | 1.359 |
| Tb927.11.18800 | 29.767 | 30.686 | 11.647 | 0.322 | 1.655 | 0.333 | 5.318 | 1.552 |
| Tb927.11.12160 | 563.102 | 1050.999 | 427.604 | 28.686 | 17.214 | 34.612 | 5.291 | 11.773 |
| Tb927.2.5440 | 4591.635 | 6060.503 | 918.434 | 140.852 | 159.888 | 167.736 | 5.278 | 6.442 |
| Tb927.7.6720 | 6643.111 | 10391.077 | 337.757 | 384.201 | 214.508 | 212.665 | 5.264 | 3.117 |
| Tb927.2.5030 | 4470.084 | 12420.195 | 14606.754 | 311.035 | 242.977 | 416.345 | 5.263 | 8.123 |
| Tb927.2.2770 | 19.845 | 53.701 | 3.328 | 1.612 | 0.993 | 1.664 | 5.238 | 1.848 |
| Tb927.11.3890 | 17733.980 | 32699.865 | 15039.349 | 857.362 | 831.218 | 935.527 | 5.224 | 24.815 |
| Tb927.5.2080 | 5769.931 | 5899.401 | 1221.250 | 186.944 | 124.799 | 163.077 | 5.220 | 6.326 |
| Tb927.10.11800 | 74.419 | 168.773 | 24.957 | 3.223 | 6.621 | 3.994 | 5.194 | 4.109 |

| | | | | | | | | |
|---|---|---|---|---|---|---|---|---|
| Tb927.10.14400 | 200.931 | 164.938 | 134.770 | 0.967 | 6.952 | 5.658 | 5.189 | 3.825 |
| Tb927.1.1560 | 10421.101 | 10590.537 | 2948.305 | 255.597 | 326.065 | 290.210 | 5.187 | 8.064 |
| Tb927.4.4500 | 10455.830 | 13743.533 | 6651.988 | 407.730 | 370.092 | 360.100 | 5.179 | 18.153 |
| Tb927.10.2690 | 7724.663 | 9228.842 | 10591.935 | 234.969 | 277.404 | 253.268 | 5.176 | 20.508 |
| Tb927.6.1200 | 64.496 | 230.146 | 84.855 | 2.901 | 8.607 | 7.655 | 5.172 | 5.349 |
| Tb927.10.10020 | 41103.938 | 52714.868 | 53962.962 | 1562.912 | 1415.156 | 1422.760 | 5.167 | 22.431 |
| Tb927.11.16780 | 426.667 | 391.248 | 216.298 | 1.934 | 12.248 | 18.970 | 5.147 | 3.542 |
| Tb927.4.4750 | 2103.569 | 4675.793 | 1351.029 | 191.778 | 132.081 | 72.220 | 5.146 | 9.249 |
| Tb927.7.5170 | 2.481 | 34.522 | 3.328 | 1.934 | 0.662 | 0.333 | 5.141 | 1.243 |
| Tb927.2.5890 | 9795.984 | 5462.124 | 3971.560 | 151.811 | 132.081 | 180.716 | 5.140 | 10.442 |
| Tb927.5.4670 | 9.922 | 26.850 | 6.655 | 1.289 | 0.331 | 0.666 | 5.137 | 1.356 |
| Tb927.10.1460 | 4.961 | 19.179 | 8.319 | 0.645 | 0.662 | 0.333 | 5.132 | 1.173 |
| Tb927.7.7550 | 7.442 | 23.015 | 4.991 | 0.645 | 0.993 | 0.333 | 5.131 | 1.242 |
| Tb927.9.1780 | 52.093 | 46.029 | 8.319 | 1.289 | 1.655 | 0.998 | 5.130 | 1.904 |
| Tb927.10.13513 | 9674.433 | 5692.270 | 3795.194 | 92.505 | 193.653 | 202.015 | 5.129 | 7.868 |
| Tb927.1.4870 | 64.496 | 61.372 | 96.502 | 0.967 | 0.662 | 3.661 | 5.123 | 2.709 |
| Tb927.4.660 | 10173.039 | 14111.766 | 5770.159 | 440.607 | 409.154 | 368.087 | 5.119 | 15.355 |
| Tb927.10.16070 | 2170.546 | 5807.343 | 1600.603 | 175.662 | 191.667 | 140.446 | 5.101 | 17.617 |
| Tb927.9.6940 | 66.977 | 1277.309 | 389.336 | 31.587 | 44.358 | 38.939 | 5.060 | 4.868 |
| Tb927.4.4310 | 8577.997 | 13931.485 | 6315.894 | 331.986 | 484.629 | 454.285 | 5.039 | 16.577 |
| Tb927.11.2830 | 14796.921 | 8223.872 | 7956.430 | 245.283 | 218.149 | 297.532 | 5.019 | 13.107 |
| Tb927.10.1350 | 9339.549 | 10628.895 | 3896.687 | 327.473 | 322.093 | 353.111 | 4.991 | 10.707 |
| Tb927.7.6400 | 62.016 | 2263.099 | 387.672 | 39.000 | 99.971 | 74.882 | 4.989 | 4.118 |
| Tb927.3.2600 | 4217.061 | 8327.438 | 3833.462 | 164.381 | 253.239 | 372.414 | 4.983 | 11.234 |
| Tb927.11.1750 | 8828.540 | 4104.265 | 2244.505 | 116.034 | 135.061 | 142.110 | 4.969 | 6.720 |
| Tb927.6.430 | 4080.626 | 6501.615 | 3873.394 | 223.688 | 221.791 | 191.033 | 4.937 | 21.608 |
| Tb927.11.11930 | 2.481 | 49.865 | 1.664 | 0.645 | 2.317 | 1.997 | 4.916 | 1.482 |
| Tb927.5.2820 | 79.380 | 49.865 | 9.983 | 0.645 | 0.331 | 3.994 | 4.913 | 1.300 |
| Tb927.9.17670 | 2.481 | 23.015 | 46.587 | 0.322 | 1.655 | 0.333 | 4.903 | 1.008 |
| Tb927.7.5580 | 3835.045 | 2527.767 | 54.906 | 124.736 | 85.737 | 43.598 | 4.899 | 1.839 |
| Tb927.11.18430 | 14.884 | 19.179 | 3.328 | 1.289 | 0.331 | 0.333 | 4.877 | 0.988 |
| Tb927.1.670 | 14.884 | 2182.548 | 133.106 | 117.323 | 55.282 | 52.251 | 4.864 | 3.472 |
| Tb927.8.6880 | 1937.367 | 1695.406 | 715.446 | 35.777 | 72.165 | 66.895 | 4.863 | 6.810 |
| Tb927.11.4430 | 12.403 | 19.179 | 1.664 | 0.322 | 1.324 | 0.333 | 4.863 | 0.894 |
| Tb927.11.3690 | 2.481 | 53.701 | 1.664 | 0.967 | 1.324 | 3.328 | 4.843 | 1.491 |
| Tb927.7.6470 | 8749.160 | 21660.544 | 9059.548 | 754.865 | 722.309 | 797.079 | 4.837 | 22.612 |
| Tb927.3.1620 | 2.481 | 122.744 | 1.664 | 9.992 | 1.324 | 1.664 | 4.825 | 1.616 |
| Tb927.2.2120 | 1329.614 | 2151.862 | 499.149 | 59.951 | 99.640 | 71.554 | 4.804 | 7.460 |
| Tb927.9.14040 | 4.961 | 15.343 | 3.328 | 0.322 | 0.331 | 0.998 | 4.802 | 0.868 |
| Tb927.11.360 | 4909.155 | 5569.525 | 875.174 | 130.216 | 272.107 | 196.690 | 4.802 | 4.391 |
| Tb927.10.2630 | 15853.667 | 12980.216 | 5728.563 | 493.789 | 398.230 | 515.189 | 4.790 | 8.319 |
| Tb927.11.16790 | 37430.134 | 24307.219 | 21899.316 | 822.229 | 895.107 | 924.877 | 4.787 | 14.242 |
| Tb927.3.4510 | 71.938 | 222.474 | 61.562 | 5.157 | 6.952 | 12.314 | 4.773 | 5.081 |
| Tb927.7.340 | 4447.759 | 6777.790 | 930.080 | 243.671 | 210.205 | 289.877 | 4.773 | 5.280 |
| Tb927.6.1940 | 7846.213 | 10517.657 | 3227.828 | 399.350 | 331.362 | 425.663 | 4.770 | 9.283 |
| Tb927.10.8680 | 706.978 | 1848.837 | 843.561 | 107.331 | 45.682 | 50.920 | 4.765 | 8.142 |
| Tb927.9.760 | 7.442 | 38.358 | 1.664 | 1.612 | 1.655 | 0.998 | 4.753 | 1.321 |
| Tb927.11.13280 | 2120.933 | 3064.773 | 893.476 | 70.910 | 97.654 | 172.395 | 4.753 | 6.502 |
| Tb927.9.13630 | 6320.630 | 3156.832 | 2119.718 | 121.513 | 93.351 | 138.782 | 4.743 | 7.231 |
| Tb927.11.1910 | 5541.714 | 13294.749 | 1234.561 | 472.194 | 486.946 | 566.442 | 4.708 | 5.494 |
| Tb927.10.1660 | 3854.890 | 5726.792 | 1815.237 | 185.010 | 232.715 | 240.288 | 4.707 | 10.069 |
| Tb927.6.1660 | 4125.278 | 4261.531 | 1400.944 | 281.705 | 81.434 | 135.121 | 4.681 | 4.637 |
| Tb927.10.14160 | 260.466 | 6616.688 | 144.753 | 241.093 | 230.397 | 304.521 | 4.677 | 11.653 |
| Tb927.2.3730 | 384.497 | 4764.016 | 622.272 | 94.116 | 218.149 | 253.601 | 4.659 | 7.039 |
| Tb927.4.2770 | 89.302 | 233.981 | 96.502 | 11.926 | 9.269 | 6.989 | 4.638 | 6.411 |
| Tb927.10.3540 | 4110.394 | 14767.681 | 9047.901 | 662.038 | 528.656 | 598.391 | 4.630 | 9.755 |
| Tb927.8.2510 | 12.403 | 103.566 | 6.655 | 0.967 | 6.621 | 4.992 | 4.627 | 1.835 |
| Tb927.11.7890 | 11329.009 | 12186.214 | 9658.527 | 472.516 | 498.532 | 519.848 | 4.616 | 19.367 |
| Tb927.8.7680 | 14.884 | 34.522 | 4.991 | 0.645 | 0.993 | 2.662 | 4.592 | 1.225 |
| Tb927.11.3400 | 3495.199 | 7625.493 | 1974.965 | 302.977 | 339.306 | 310.511 | 4.586 | 12.218 |
| Tb927.3.2470 | 4095.510 | 6800.805 | 4810.129 | 88.315 | 455.498 | 307.183 | 4.583 | 4.695 |
| Tb927.11.15870 | 2520.314 | 3762.882 | 757.042 | 156.968 | 179.750 | 134.788 | 4.581 | 6.274 |
| Tb927.1.4830 | 31848.730 | 37195.377 | 17140.765 | 1513.598 | 1429.722 | 1756.235 | 4.569 | 11.488 |
| Tb927.10.8930 | 4.961 | 345.219 | 4.991 | 13.860 | 14.234 | 15.642 | 4.566 | 6.003 |
| Tb927.7.3420 | 2495.508 | 4276.874 | 395.991 | 138.918 | 196.301 | 212.332 | 4.550 | 3.893 |
| Tb927.6.170 | 208.372 | 790.167 | 266.213 | 21.595 | 41.048 | 38.939 | 4.545 | 8.158 |
| Tb927.11.20300 | 203.411 | 249.324 | 249.574 | 3.223 | 9.269 | 19.636 | 4.542 | 3.307 |
| Tb927.3.3840 | 9.922 | 30.686 | 53.243 | 0.322 | 2.317 | 1.331 | 4.537 | 1.233 |
| Tb927.5.1140 | 1810.855 | 11645.371 | 2811.871 | 547.616 | 410.147 | 582.417 | 4.504 | 11.978 |
| Tb927.5.1160 | 2068.840 | 1963.910 | 612.289 | 99.273 | 51.310 | 111.491 | 4.491 | 4.861 |
| Tb927.4.320 | 3190.082 | 8070.442 | 2074.795 | 292.019 | 405.844 | 390.718 | 4.475 | 11.978 |
| Tb927.6.4500 | 501.086 | 629.065 | 331.102 | 17.727 | 14.565 | 52.584 | 4.475 | 4.224 |
| Tb927.8.1810 | 1413.956 | 5278.008 | 56.570 | 276.870 | 231.722 | 208.006 | 4.466 | 2.121 |
| Tb927.10.8980 | 49.612 | 57.536 | 6.655 | 1.934 | 3.310 | 2.662 | 4.449 | 1.552 |
| Tb927.10.10280 | 19.845 | 88.223 | 21.630 | 1.289 | 8.938 | 1.997 | 4.437 | 1.611 |
| Tb927.3.5160 | 20854.605 | 27575.288 | 8708.480 | 1510.052 | 1183.766 | 1133.216 | 4.434 | 8.052 |
| Tb927.6.5240 | 74.419 | 141.923 | 68.217 | 6.446 | 5.628 | 7.987 | 4.408 | 4.853 |
| Tb927.10.14150 | 808.683 | 1572.662 | 144.753 | 58.662 | 70.841 | 93.187 | 4.405 | 3.709 |
| Tb927.5.2510 | 25456.162 | 7587.136 | 27133.721 | 343.267 | 389.623 | 341.462 | 4.405 | 17.995 |
| Tb927.9.4990 | 416.745 | 989.626 | 545.736 | 28.364 | 60.910 | 50.920 | 4.405 | 7.602 |
| Tb927.11.140 | 7.442 | 23.015 | 3.328 | 0.967 | 1.986 | 0.333 | 4.393 | 0.905 |

| | | | | | | | | |
|---|---|---|---|---|---|---|---|---|
| Tb927.7.2780 | 6285.901 | 8994.860 | 9344.063 | 400.639 | 409.154 | 478.913 | 4.388 | 13.311 |
| Tb927.8.3220 | 17064.212 | 21062.165 | 6359.154 | 1212.877 | 936.486 | 868.300 | 4.388 | 6.991 |
| Tb927.3.440 | 7.442 | 23.015 | 11.647 | 0.322 | 0.993 | 1.997 | 4.384 | 0.998 |
| Tb927.6.4230 | 59.535 | 95.894 | 48.251 | 4.512 | 1.655 | 7.655 | 4.380 | 2.412 |
| Tb927.10.6850 | 1203.103 | 10049.695 | 5638.716 | 415.788 | 456.491 | 577.092 | 4.379 | 4.464 |
| Tb927.4.610 | 6858.925 | 1001.134 | 5768.495 | 39.645 | 41.710 | 63.899 | 4.370 | 10.980 |
| Tb927.9.13150 | 4.961 | 540.842 | 3.328 | 29.008 | 13.903 | 36.276 | 4.357 | 4.318 |
| Tb927.8.7700 | 19.845 | 38.358 | 13.311 | 0.645 | 1.655 | 3.328 | 4.356 | 1.349 |
| Tb927.6.1150 | 39.690 | 76.715 | 8.319 | 0.645 | 7.945 | 2.662 | 4.355 | 1.233 |
| Tb927.2.4930 | 1329.614 | 448.784 | 59.898 | 23.207 | 28.800 | 13.978 | 4.351 | 1.885 |
| Tb927.2.2970 | 1213.025 | 1937.059 | 148.081 | 167.282 | 69.847 | 51.253 | 4.333 | 2.449 |
| Tb927.1.3830 | 2927.136 | 8051.263 | 3279.407 | 430.937 | 356.851 | 413.349 | 4.330 | 16.080 |
| Tb927.5.3290 | 2907.291 | 12128.677 | 2241.177 | 611.434 | 531.304 | 673.939 | 4.324 | 14.242 |
| Tb927.11.15530 | 121.551 | 368.233 | 108.149 | 19.984 | 8.276 | 27.290 | 4.314 | 4.213 |
| Tb927.6.3060 | 1066.668 | 1557.319 | 217.962 | 121.836 | 58.261 | 55.246 | 4.311 | 3.372 |
| Tb927.9.5710 | 9438.774 | 3540.408 | 4988.159 | 136.018 | 174.122 | 227.974 | 4.303 | 8.236 |
| Tb927.6.2750 | 40468.898 | 22308.788 | 11809.857 | 1111.669 | 1076.843 | 1221.078 | 4.295 | 5.650 |
| Tb927.8.6330 | 2068.840 | 3222.039 | 1643.863 | 125.059 | 208.880 | 159.083 | 4.293 | 10.602 |
| Tb927.3.5450 | 9155.983 | 14326.568 | 7382.409 | 821.585 | 774.612 | 596.395 | 4.293 | 13.474 |
| Tb927.11.20100 | 146.357 | 199.460 | 88.183 | 0.967 | 13.903 | 15.975 | 4.278 | 1.763 |
| Tb927.1.1090 | 42.171 | 521.664 | 44.923 | 29.653 | 27.145 | 23.962 | 4.276 | 7.986 |
| Tb927.2.6070 | 384.497 | 4322.903 | 534.089 | 167.282 | 282.038 | 223.315 | 4.269 | 9.755 |
| Tb927.7.3300 | 228.217 | 9113.769 | 188.013 | 428.681 | 513.760 | 477.249 | 4.267 | 14.602 |
| Tb927.6.3410 | 3200.005 | 5362.394 | 1820.229 | 287.829 | 261.845 | 297.199 | 4.248 | 10.422 |
| Tb927.1.2260 | 2.481 | 115.073 | 24.957 | 0.322 | 4.965 | 12.980 | 4.241 | 0.960 |
| Tb927.9.4755 | 183.566 | 1284.980 | 549.064 | 40.934 | 32.441 | 131.127 | 4.237 | 2.953 |
| Tb927.11.12430 | 218.295 | 483.306 | 188.013 | 8.703 | 21.848 | 47.259 | 4.220 | 3.136 |
| Tb927.11.13960 | 612.714 | 1016.477 | 123.123 | 24.818 | 49.986 | 88.860 | 4.220 | 2.732 |
| Tb927.10.13900 | 5182.023 | 4085.086 | 3397.539 | 279.126 | 205.570 | 176.056 | 4.213 | 9.609 |
| Tb927.9.9230 | 101.706 | 134.252 | 84.855 | 3.868 | 13.241 | 4.659 | 4.210 | 2.764 |
| Tb927.8.4695 | 1346.979 | 1380.874 | 796.974 | 72.521 | 58.261 | 93.187 | 4.209 | 8.231 |
| Tb927.11.6170 | 22.326 | 38.358 | 21.630 | 2.256 | 0.993 | 2.995 | 4.204 | 1.550 |
| Tb927.11.14020 | 2.481 | 38.358 | 3.328 | 0.645 | 4.303 | 1.331 | 4.197 | 0.956 |
| Tb927.11.1220 | 68338.707 | 42105.152 | 41214.705 | 2234.620 | 2338.401 | 2319.016 | 4.196 | 11.484 |
| Tb927.11.16150 | 372.094 | 498.649 | 197.996 | 3.545 | 22.841 | 55.912 | 4.184 | 1.908 |
| Tb927.11.18470 | 114.109 | 118.909 | 33.277 | 3.868 | 7.614 | 8.320 | 4.172 | 2.418 |
| Tb927.6.1650 | 34.729 | 84.387 | 126.451 | 3.223 | 4.965 | 5.991 | 4.159 | 2.285 |
| Tb927.4.2170 | 99.225 | 410.426 | 186.349 | 7.413 | 15.889 | 45.928 | 4.153 | 2.433 |
| Tb927.7.7190 | 1128.684 | 847.703 | 1056.531 | 97.017 | 27.476 | 19.303 | 4.144 | 3.160 |
| Tb927.11.2570 | 2.481 | 11.507 | 4.991 | 1.289 | 0.331 | 0.333 | 4.141 | 0.608 |
| Tb927.9.15320 | 4.961 | 15.343 | 1.664 | 0.645 | 1.655 | 0.333 | 4.128 | 0.654 |
| Tb927.6.450 | 168.682 | 433.441 | 76.536 | 18.050 | 28.138 | 28.289 | 4.126 | 4.827 |
| Tb927.10.15690 | 4693.340 | 7548.778 | 3863.411 | 454.466 | 433.650 | 454.950 | 4.076 | 14.563 |
| Tb927.11.10230 | 2780.779 | 2105.833 | 818.604 | 63.819 | 144.329 | 167.070 | 4.074 | 3.656 |
| Tb927.5.3910 | 1093.955 | 1277.309 | 111.477 | 70.265 | 108.909 | 49.256 | 4.068 | 2.224 |
| Tb927.5.3050 | 228.217 | 421.934 | 349.404 | 18.694 | 21.186 | 35.943 | 4.062 | 5.486 |
| Tb927.8.4840 | 295.194 | 456.456 | 277.859 | 20.306 | 17.214 | 44.596 | 4.060 | 4.600 |
| Tb927.10.4130 | 5492.101 | 8473.197 | 2091.433 | 542.459 | 544.215 | 447.629 | 4.050 | 6.188 |
| Tb927.11.16615 | 6578.615 | 11660.714 | 5706.933 | 685.889 | 642.200 | 789.757 | 4.046 | 13.864 |
| Tb927.11.13500 | 3894.579 | 6866.013 | 6048.018 | 312.647 | 480.326 | 454.285 | 4.046 | 8.939 |
| Tb927.3.4560 | 7967.764 | 15580.862 | 5685.303 | 895.395 | 897.093 | 1042.692 | 4.043 | 12.165 |
| Tb927.7.3040 | 312.559 | 1515.126 | 347.740 | 80.579 | 115.861 | 81.206 | 4.033 | 9.460 |
| Tb927.3.2070 | 10381.411 | 7268.768 | 1610.586 | 401.929 | 490.256 | 455.283 | 4.016 | 3.085 |
| Tb927.10.12780 | 1840.623 | 2190.220 | 3.328 | 129.571 | 150.950 | 128.797 | 4.005 | 0.987 |
| Tb927.8.4200 | 585.427 | 4058.235 | 3648.777 | 300.077 | 251.914 | 208.339 | 4.001 | 3.034 |
| Tb927.8.6510 | 9.922 | 441.113 | 1602.267 | 7.091 | 44.358 | 31.617 | 3.994 | 1.002 |
| Tb927.11.3720 | 200.931 | 4085.086 | 257.893 | 274.936 | 281.045 | 214.995 | 3.991 | 10.815 |
| Tb927.8.3930 | 3619.230 | 4871.417 | 2607.220 | 326.829 | 285.017 | 317.833 | 3.974 | 11.676 |
| Tb927.11.10520 | 54.574 | 80.551 | 128.115 | 7.413 | 1.324 | 6.656 | 3.972 | 1.764 |
| Tb927.6.480 | 151.318 | 410.426 | 74.872 | 15.471 | 32.441 | 30.618 | 3.971 | 3.980 |
| Tb927.10.3270 | 320.000 | 855.375 | 367.706 | 101.530 | 12.248 | 50.254 | 3.967 | 2.405 |
| Tb927.9.4530 | 1468.529 | 2731.062 | 1430.893 | 88.637 | 194.315 | 241.952 | 3.964 | 5.547 |
| Tb927.9.8200 | 1590.080 | 2144.191 | 1475.816 | 99.273 | 150.950 | 164.075 | 3.957 | 9.106 |
| Tb927.9.15350 | 235.659 | 72.879 | 41.596 | 2.256 | 8.276 | 3.661 | 3.946 | 1.612 |
| Tb927.7.3500 | 136.434 | 448.784 | 134.770 | 58.984 | 15.558 | 12.980 | 3.943 | 2.484 |
| Tb927.9.1880 | 111.628 | 88.223 | 69.881 | 1.612 | 8.938 | 6.989 | 3.917 | 1.904 |
| Tb927.6.3850 | 44.651 | 1714.585 | 23.294 | 81.868 | 135.392 | 124.138 | 3.913 | 6.198 |
| Tb927.9.4850 | 3363.726 | 2754.077 | 1410.927 | 189.522 | 128.440 | 230.970 | 3.912 | 5.262 |
| Tb927.10.5860 | 1895.197 | 2113.504 | 1332.727 | 140.208 | 131.419 | 150.430 | 3.909 | 10.478 |
| Tb927.6.1040 | 116.589 | 199.460 | 116.468 | 10.959 | 13.241 | 15.975 | 3.897 | 5.002 |
| Tb927.11.7250 | 506.047 | 698.109 | 520.778 | 24.174 | 68.854 | 47.925 | 3.893 | 4.707 |
| Tb927.6.1640 | 44.651 | 65.208 | 119.796 | 2.579 | 4.303 | 6.323 | 3.890 | 2.006 |
| Tb927.8.3330 | 59.535 | 713.452 | 44.923 | 76.067 | 33.103 | 35.943 | 3.882 | 4.239 |
| Tb927.8.1250 | 12.403 | 42.193 | 49.915 | 0.645 | 2.979 | 4.992 | 3.878 | 1.066 |
| Tb927.9.6270 | 29.767 | 61.372 | 68.217 | 2.256 | 5.628 | 4.659 | 3.876 | 1.825 |
| Tb927.9.6440 | 3892.099 | 3759.046 | 3590.543 | 265.911 | 312.824 | 191.365 | 3.872 | 9.407 |
| Tb927.4.2390 | 277.830 | 318.368 | 126.451 | 24.818 | 6.952 | 33.614 | 3.869 | 2.407 |
| Tb927.11.7390 | 29.767 | 851.539 | 81.528 | 56.083 | 77.130 | 41.934 | 3.866 | 4.053 |
| Tb927.4.1990 | 1215.506 | 3617.123 | 1056.531 | 271.713 | 216.494 | 255.930 | 3.866 | 11.619 |
| Tb927.9.2700 | 267.907 | 567.693 | 168.047 | 19.017 | 42.703 | 55.246 | 3.864 | 3.827 |
| Tb927.7.7510 | 5325.899 | 4081.250 | 3330.985 | 232.390 | 278.728 | 329.814 | 3.864 | 8.507 |

| | | | | | | | | |
|---|---|---|---|---|---|---|---|---|
| Tb927.11.540 | 411.784 | 498.649 | 31.613 | 10.959 | 52.634 | 39.937 | 3.853 | 1.451 |
| Tb927.10.15120 | 106.667 | 134.252 | 28.285 | 11.926 | 3.972 | 11.981 | 3.852 | 1.835 |
| Tb927.10.7670 | 6657.995 | 12542.939 | 2766.947 | 789.031 | 797.784 | 1018.730 | 3.852 | 5.952 |
| Tb927.8.2650 | 13526.842 | 3831.926 | 2302.739 | 219.175 | 318.452 | 261.921 | 3.846 | 2.909 |
| Tb927.9.10470 | 9.922 | 72.879 | 4.991 | 10.959 | 3.972 | 0.333 | 3.839 | 0.859 |
| Tb927.10.4710 | 801.242 | 2201.727 | 682.170 | 77.356 | 164.191 | 235.962 | 3.790 | 4.486 |
| Tb927.10.15670 | 2421.089 | 958.940 | 574.021 | 47.381 | 80.440 | 80.207 | 3.790 | 3.138 |
| Tb927.9.16950 | 76.899 | 72.879 | 44.923 | 3.545 | 1.655 | 10.650 | 3.787 | 1.444 |
| Tb927.5.1910 | 5581.404 | 3152.996 | 1237.889 | 176.629 | 242.314 | 266.913 | 3.786 | 3.259 |
| Tb927.11.9360 | 3648.998 | 3444.514 | 1081.489 | 230.779 | 267.142 | 255.598 | 3.778 | 4.228 |
| Tb927.9.2250 | 4.961 | 34.522 | 33.277 | 2.579 | 2.648 | 2.330 | 3.777 | 1.040 |
| Tb927.11.15560 | 1535.506 | 1396.217 | 687.161 | 128.604 | 75.806 | 101.507 | 3.775 | 5.088 |
| Tb927.10.13790 | 4.961 | 34.522 | 11.647 | 0.967 | 0.993 | 5.658 | 3.766 | 0.806 |
| Tb927.9.3680 | 9706.681 | 8799.236 | 3407.522 | 850.271 | 369.430 | 725.192 | 3.763 | 3.794 |
| Tb927.6.3030 | 4115.355 | 8170.172 | 3540.628 | 643.988 | 603.800 | 570.103 | 3.753 | 12.414 |
| Tb927.6.3780 | 250.543 | 2382.008 | 8.319 | 170.828 | 166.177 | 194.028 | 3.750 | 1.468 |
| Tb927.10.13820 | 1986.980 | 3851.104 | 2954.960 | 228.522 | 320.107 | 311.510 | 3.748 | 8.314 |
| Tb927.6.1010 | 131.473 | 176.445 | 104.821 | 10.959 | 14.565 | 13.978 | 3.744 | 4.454 |
| Tb927.11.9810 | 6809.313 | 5155.263 | 193.004 | 506.681 | 354.203 | 305.852 | 3.728 | 1.354 |
| Tb927.9.10690 | 188.527 | 256.996 | 143.089 | 14.827 | 19.200 | 24.295 | 3.725 | 4.768 |
| Tb927.8.7960 | 4519.697 | 6877.520 | 2613.875 | 669.451 | 406.506 | 492.891 | 3.717 | 6.595 |
| Tb927.11.19130 | 12.403 | 11.507 | 9.983 | 0.645 | 0.662 | 1.331 | 3.711 | 0.716 |
| Tb927.5.4730 | 193.489 | 172.609 | 159.728 | 19.661 | 10.593 | 9.319 | 3.709 | 3.594 |
| Tb927.9.17760 | 1652.096 | 3843.433 | 1442.540 | 333.920 | 229.404 | 327.152 | 3.695 | 9.027 |
| Tb927.11.1580 | 64.496 | 92.058 | 6.655 | 0.322 | 16.552 | 4.659 | 3.681 | 0.738 |
| Tb927.9.11490 | 538.295 | 836.196 | 554.055 | 62.529 | 68.192 | 65.231 | 3.678 | 9.572 |
| Tb927.5.520 | 18527.780 | 9290.214 | 9663.518 | 807.403 | 751.771 | 623.352 | 3.675 | 6.879 |
| Tb927.5.1990 | 1034.420 | 2044.461 | 935.072 | 123.770 | 158.564 | 199.020 | 3.672 | 8.070 |
| Tb927.11.15375 | 96.744 | 111.237 | 36.604 | 1.934 | 2.979 | 21.300 | 3.671 | 1.083 |
| Tb927.5.3490 | 5070.395 | 4787.030 | 1593.948 | 401.606 | 379.361 | 353.444 | 3.662 | 4.216 |
| Tb927.1.3170 | 10711.334 | 15097.556 | 7908.179 | 1468.474 | 1159.932 | 979.458 | 3.650 | 8.483 |
| Tb927.2.5860 | 6727.452 | 9017.875 | 3306.028 | 514.739 | 839.494 | 808.727 | 3.645 | 5.466 |
| Tb927.11.3180 | 6764.661 | 7644.672 | 4665.376 | 557.285 | 591.883 | 686.919 | 3.643 | 9.173 |
| Tb927.3.3180 | 1855.507 | 1503.618 | 1400.944 | 123.447 | 81.103 | 156.753 | 3.642 | 6.199 |
| Tb927.5.3340 | 55007.835 | 86684.370 | 49387.432 | 5101.624 | 7989.757 | 7777.424 | 3.639 | 8.587 |
| Tb927.5.3240 | 109.147 | 1956.238 | 535.753 | 121.191 | 158.233 | 192.031 | 3.638 | 2.741 |
| Tb927.9.11470 | 513.489 | 820.853 | 529.098 | 65.753 | 70.179 | 63.899 | 3.623 | 9.193 |
| Tb927.10.1070 | 3517.525 | 3494.379 | 855.208 | 230.134 | 263.169 | 359.767 | 3.619 | 3.119 |
| Tb927.11.7310 | 19341.424 | 32024.771 | 16465.251 | 1796.269 | 2891.553 | 3144.716 | 3.617 | 7.456 |
| Tb927.10.10070 | 44.651 | 560.021 | 29.949 | 45.447 | 27.807 | 63.899 | 3.615 | 3.685 |
| Tb927.7.6540 | 17.364 | 88.223 | 8.319 | 1.934 | 6.621 | 13.312 | 3.598 | 1.150 |
| Tb927.6.960 | 153.799 | 157.266 | 119.796 | 9.347 | 13.903 | 15.975 | 3.589 | 3.656 |
| Tb927.11.11450 | 151.318 | 249.324 | 88.183 | 1.612 | 17.545 | 43.931 | 3.568 | 1.140 |
| Tb927.6.1020 | 198.450 | 134.252 | 109.813 | 11.281 | 14.234 | 8.986 | 3.545 | 3.165 |
| Tb927.10.8130 | 4.961 | 180.281 | 4.991 | 24.174 | 2.317 | 19.969 | 3.541 | 1.179 |
| Tb927.9.9160 | 47.132 | 95.894 | 6.655 | 11.603 | 10.262 | 2.995 | 3.532 | 1.096 |
| Tb927.11.690 | 431.629 | 2025.282 | 509.132 | 174.373 | 216.825 | 138.116 | 3.521 | 7.240 |
| Tb927.7.7100 | 42202.854 | 53182.830 | 30120.294 | 4617.183 | 4508.638 | 4831.727 | 3.515 | 9.639 |
| Tb927.11.1590 | 1086.513 | 2029.118 | 397.655 | 131.827 | 168.826 | 232.967 | 3.512 | 3.683 |
| Tb927.9.11820 | 168.682 | 1300.323 | 161.391 | 113.778 | 69.516 | 159.083 | 3.510 | 4.623 |
| Tb927.11.5000 | 2579.849 | 5278.008 | 938.399 | 593.707 | 382.340 | 414.681 | 3.509 | 3.978 |
| Tb927.11.9620 | 2788.221 | 5063.205 | 2598.901 | 427.392 | 435.636 | 472.257 | 3.508 | 11.104 |
| Tb927.7.4750 | 24297.711 | 40359.880 | 23611.396 | 2644.284 | 3923.376 | 4241.989 | 3.486 | 7.920 |
| Tb927.11.8060 | 2597.213 | 747.973 | 552.391 | 84.769 | 56.275 | 59.906 | 3.481 | 2.534 |
| Tb927.4.330 | 2274.732 | 540.842 | 1311.097 | 67.042 | 23.834 | 54.914 | 3.476 | 3.454 |
| Tb927.10.16125 | 131.473 | 1108.535 | 232.936 | 111.844 | 99.971 | 87.862 | 3.472 | 5.547 |
| Tb927.8.3490 | 932.715 | 1373.203 | 713.783 | 120.546 | 114.868 | 136.119 | 3.471 | 8.172 |
| Tb927.11.3100 | 280.310 | 709.616 | 347.740 | 69.620 | 61.241 | 62.235 | 3.463 | 7.182 |
| Tb927.6.1000 | 133.954 | 138.087 | 86.519 | 11.281 | 13.572 | 12.980 | 3.453 | 3.286 |
| Tb927.1.2430 | 4.961 | 69.044 | 3.328 | 10.636 | 4.634 | 3.661 | 3.451 | 1.126 |
| Tb927.6.1030 | 158.760 | 157.266 | 93.174 | 9.669 | 17.545 | 15.975 | 3.450 | 2.888 |
| Tb927.2.1170 | 7.442 | 19.179 | 4.991 | 0.967 | 2.317 | 1.997 | 3.446 | 0.700 |
| Tb927.7.4330 | 493.644 | 1200.593 | 247.911 | 140.852 | 114.206 | 75.881 | 3.444 | 4.130 |
| Tb927.11.14330 | 1267.599 | 1783.629 | 956.702 | 147.943 | 164.522 | 182.047 | 3.436 | 8.095 |
| Tb927.11.780 | 2641.864 | 2972.715 | 1958.327 | 256.564 | 298.921 | 268.910 | 3.435 | 8.631 |
| Tb927.11.11220 | 57.054 | 256.996 | 111.477 | 2.256 | 43.034 | 26.292 | 3.429 | 1.130 |
| Tb927.9.6460 | 34.729 | 149.595 | 89.847 | 13.537 | 11.586 | 16.640 | 3.426 | 2.239 |
| Tb927.10.2130 | 188.527 | 916.747 | 3239.475 | 48.025 | 104.606 | 103.504 | 3.425 | 1.334 |
| Tb927.5.580 | 235.659 | 797.838 | 389.336 | 54.794 | 77.461 | 92.521 | 3.413 | 4.654 |
| Tb927.6.970 | 173.644 | 145.759 | 99.830 | 10.959 | 16.221 | 13.978 | 3.410 | 3.069 |
| Tb927.9.3340 | 6397.529 | 7506.585 | 4370.878 | 704.906 | 660.737 | 800.074 | 3.378 | 7.888 |
| Tb927.1.1330 | 1160.932 | 744.138 | 334.430 | 74.455 | 80.109 | 60.904 | 3.373 | 2.935 |
| Tb927.11.13160 | 2.481 | 30.686 | 9.983 | 1.934 | 5.628 | 1.331 | 3.372 | 0.684 |
| Tb927.3.5630 | 1421.397 | 3287.247 | 1499.110 | 337.465 | 375.720 | 242.285 | 3.368 | 7.269 |
| Tb927.1.1720 | 27.287 | 130.416 | 113.140 | 16.760 | 16.221 | 4.992 | 3.365 | 1.356 |
| Tb927.3.1090 | 96.744 | 1177.579 | 983.323 | 118.935 | 104.606 | 119.479 | 3.364 | 1.646 |
| Tb927.11.15230 | 203.411 | 107.401 | 176.366 | 2.579 | 1.324 | 27.623 | 3.354 | 0.914 |
| Tb927.11.13870 | 307.597 | 655.915 | 848.553 | 45.124 | 89.378 | 58.242 | 3.352 | 2.905 |
| Tb927.11.720 | 4192.254 | 3482.871 | 828.587 | 378.077 | 296.935 | 350.116 | 3.349 | 2.418 |
| Tb927.3.650 | 49.612 | 345.219 | 99.830 | 28.686 | 36.413 | 36.942 | 3.343 | 3.367 |
| Tb927.4.3860 | 4.961 | 84.387 | 8.319 | 4.512 | 12.910 | 7.655 | 3.336 | 1.242 |

| | | | | | | | | |
|---|---|---|---|---|---|---|---|---|
| Tb927.8.1540 | 3698.610 | 5811.178 | 2439.173 | 597.575 | 548.849 | 583.748 | 3.333 | 7.607 |
| Tb927.10.13330 | 5685.590 | 6946.564 | 3480.730 | 627.872 | 672.323 | 775.113 | 3.328 | 6.704 |
| Tb927.6.980 | 146.357 | 122.744 | 101.494 | 13.537 | 12.579 | 10.650 | 3.324 | 3.093 |
| Tb927.10.16420 | 66.977 | 187.952 | 173.038 | 23.851 | 16.552 | 15.975 | 3.322 | 2.403 |
| Tb927.4.570 | 1944.809 | 851.539 | 389.336 | 43.513 | 117.185 | 94.851 | 3.321 | 1.910 |
| Tb927.9.5770 | 2.481 | 53.701 | 38.268 | 13.860 | 1.655 | 0.666 | 3.315 | 0.560 |
| Tb927.11.4790 | 912.870 | 1357.859 | 133.106 | 166.638 | 119.171 | 124.138 | 3.313 | 1.887 |
| Tb927.6.1060 | 133.954 | 138.087 | 79.864 | 11.603 | 14.565 | 15.975 | 3.297 | 2.800 |
| Tb927.4.740 | 327.442 | 1971.581 | 4059.742 | 219.497 | 217.818 | 165.406 | 3.295 | 1.491 |
| Tb927.9.10560 | 1349.459 | 3018.744 | 49.915 | 331.664 | 304.879 | 303.189 | 3.269 | 1.168 |
| Tb927.4.5060 | 2168.065 | 840.032 | 1472.489 | 64.786 | 105.268 | 91.523 | 3.268 | 5.312 |
| Tb927.6.1050 | 146.357 | 115.073 | 78.200 | 12.893 | 14.565 | 8.653 | 3.257 | 2.323 |
| Tb927.8.6810 | 4.961 | 42.193 | 11.647 | 1.289 | 2.979 | 8.986 | 3.256 | 0.725 |
| Tb927.5.1220 | 53139.925 | 57862.459 | 26112.130 | 6359.947 | 5743.714 | 6086.752 | 3.254 | 5.281 |
| Tb927.11.10820 | 22.326 | 23.015 | 6.655 | 1.289 | 5.296 | 0.666 | 3.252 | 0.612 |
| Tb927.4.760 | 7816.446 | 13191.183 | 11047.824 | 1195.472 | 1487.983 | 1472.349 | 3.251 | 7.407 |
| Tb927.7.2510 | 4189.774 | 6605.181 | 2816.862 | 724.890 | 602.476 | 754.812 | 3.250 | 6.936 |
| Tb927.7.2150 | 2483.105 | 4311.396 | 3019.849 | 488.954 | 405.513 | 480.244 | 3.234 | 8.239 |
| Tb927.5.3990 | 7.442 | 92.058 | 286.179 | 3.545 | 22.841 | 2.995 | 3.233 | 0.680 |
| Tb927.3.3120 | 3324.036 | 1426.903 | 460.881 | 201.125 | 108.247 | 151.761 | 3.215 | 1.708 |
| Tb927.10.10200 | 143.876 | 299.189 | 311.136 | 22.240 | 37.406 | 38.273 | 3.197 | 2.770 |
| Tb927.9.9860 | 101.706 | 126.580 | 153.072 | 17.083 | 7.283 | 17.306 | 3.188 | 2.092 |
| Tb927.11.370 | 9585.131 | 11008.635 | 9127.765 | 1040.760 | 1172.180 | 1441.398 | 3.176 | 7.802 |
| Tb927.2.4400 | 8893.037 | 21568.486 | 10269.152 | 2207.867 | 2677.376 | 2291.393 | 3.173 | 8.537 |
| Tb927.8.8330 | 12.403 | 230.146 | 18.302 | 31.265 | 24.165 | 21.633 | 3.163 | 2.516 |
| Tb927.10.3620 | 124.031 | 122.744 | 8.319 | 20.951 | 15.558 | 5.325 | 3.138 | 0.861 |
| Tb927.3.3610 | 2.481 | 893.732 | 79.864 | 102.174 | 95.999 | 108.163 | 3.130 | 1.158 |
| Tb927.11.18290 | 22.326 | 15.343 | 1.664 | 0.645 | 0.993 | 3.661 | 3.120 | 0.460 |
| Tb927.5.3620 | 6529.002 | 3091.624 | 608.961 | 409.020 | 263.831 | 402.367 | 3.109 | 1.403 |
| Tb927.6.5095 | 612.714 | 502.485 | 166.383 | 56.405 | 61.903 | 57.243 | 3.102 | 2.285 |
| Tb927.10.6300 | 850.854 | 1699.242 | 2389.258 | 184.365 | 232.715 | 179.717 | 3.095 | 3.095 |
| Tb927.10.14720 | 39.690 | 46.029 | 4.991 | 12.570 | 1.986 | 1.664 | 3.089 | 0.608 |
| Tb927.6.2470 | 3443.106 | 5903.237 | 3525.653 | 820.295 | 590.559 | 680.262 | 3.082 | 7.199 |
| Tb927.11.16800 | 27.287 | 92.058 | 4.991 | 0.967 | 19.531 | 12.314 | 3.074 | 0.659 |
| Tb927.10.6530 | 131.473 | 264.668 | 251.238 | 15.149 | 29.462 | 49.921 | 3.071 | 1.897 |
| Tb927.4.980 | 74.419 | 387.412 | 143.089 | 41.579 | 52.965 | 43.931 | 3.069 | 3.140 |
| Tb927.6.1870 | 42.171 | 678.930 | 103.157 | 56.728 | 116.523 | 69.557 | 3.068 | 2.398 |
| Tb927.1.3220 | 66.977 | 49.865 | 33.277 | 0.645 | 2.317 | 14.976 | 3.061 | 0.652 |
| Tb927.4.2990 | 42.171 | 1131.550 | 83.191 | 119.257 | 163.198 | 124.804 | 3.059 | 3.804 |
| Tb927.11.6960 | 8553.191 | 1584.169 | 2412.552 | 200.803 | 189.350 | 183.378 | 3.051 | 2.604 |
| Tb927.4.1130 | 27.287 | 184.117 | 78.200 | 7.736 | 26.151 | 33.281 | 3.040 | 1.247 |
| Tb927.11.12480 | 768.993 | 2408.858 | 18.302 | 243.027 | 374.065 | 263.252 | 3.037 | 0.920 |
| Tb927.6.2830 | 3492.718 | 4368.932 | 5141.231 | 516.029 | 580.959 | 506.869 | 3.031 | 6.293 |
| Tb927.11.13650 | 57.054 | 134.252 | 1.664 | 15.149 | 21.186 | 12.980 | 3.030 | 0.767 |
| Tb927.7.740 | 2331.786 | 1384.710 | 3811.832 | 260.432 | 129.433 | 118.813 | 3.030 | 3.113 |
| Tb927.4.2460 | 310.078 | 510.156 | 492.493 | 46.091 | 78.454 | 62.901 | 3.030 | 3.587 |
| Tb927.8.4340 | 121.551 | 203.295 | 156.400 | 26.752 | 27.476 | 20.634 | 3.026 | 3.192 |
| Tb927.8.5380 | 96.744 | 897.568 | 169.711 | 100.885 | 110.895 | 121.143 | 3.016 | 4.122 |
| Tb927.7.6260 | 208.372 | 740.302 | 63.225 | 62.529 | 122.481 | 91.190 | 3.007 | 2.055 |
| Tb927.7.3080 | 1146.048 | 740.302 | 1472.489 | 89.282 | 108.578 | 79.874 | 2.999 | 5.476 |
| Tb927.4.2520 | 188.527 | 145.759 | 4.991 | 15.149 | 20.855 | 18.970 | 2.992 | 0.764 |
| Tb927.11.9900 | 69.457 | 1093.192 | 4.991 | 193.390 | 103.282 | 115.818 | 2.991 | 1.224 |
| Tb927.7.1000 | 1096.436 | 2151.862 | 257.893 | 261.721 | 305.872 | 249.940 | 2.981 | 2.108 |
| Tb927.2.3315 | 44.651 | 88.223 | 49.915 | 8.058 | 13.572 | 12.314 | 2.963 | 1.692 |
| Tb927.6.1130 | 141.396 | 99.730 | 26.621 | 5.157 | 22.841 | 10.650 | 2.953 | 0.955 |
| Tb927.7.4925 | 4.961 | 7.672 | 3.328 | 0.322 | 1.324 | 1.331 | 2.952 | 0.361 |
| Tb927.1.840 | 116.589 | 233.981 | 114.804 | 14.182 | 36.082 | 40.936 | 2.945 | 1.918 |
| Tb927.11.11600 | 7.442 | 46.029 | 21.630 | 9.992 | 6.290 | 1.664 | 2.943 | 0.702 |
| Tb927.10.6440 | 17.364 | 88.223 | 183.021 | 25.463 | 0.331 | 8.653 | 2.941 | 0.548 |
| Tb927.6.4760 | 233.179 | 1626.363 | 395.991 | 343.912 | 170.812 | 130.128 | 2.920 | 2.412 |
| Tb927.1.1175 | 883.102 | 797.838 | 1344.374 | 58.662 | 125.130 | 133.124 | 2.917 | 2.866 |
| Tb927.8.5530 | 565.582 | 3156.832 | 4287.687 | 329.407 | 463.112 | 464.602 | 2.913 | 1.459 |
| Tb927.1.470 | 2.481 | 11.507 | 1.664 | 1.289 | 1.986 | 1.331 | 2.906 | 0.405 |
| Tb927.5.2990 | 543.257 | 5439.110 | 477.519 | 663.327 | 674.641 | 851.327 | 2.898 | 6.258 |
| Tb927.9.3440 | 1391.630 | 2013.775 | 782.000 | 314.903 | 204.908 | 290.875 | 2.898 | 3.766 |
| Tb927.8.7760 | 2150.701 | 1553.483 | 1266.174 | 206.927 | 210.536 | 209.670 | 2.894 | 4.701 |
| Tb927.10.4140 | 151.318 | 575.364 | 1818.565 | 86.703 | 83.089 | 62.568 | 2.893 | 1.160 |
| Tb927.2.3285 | 24.806 | 76.715 | 71.545 | 6.769 | 11.586 | 12.647 | 2.892 | 1.199 |
| Tb927.10.11150 | 2832.872 | 1492.111 | 642.238 | 159.547 | 219.473 | 226.643 | 2.886 | 1.892 |
| Tb927.8.3720 | 7.442 | 15.343 | 1.664 | 0.967 | 3.310 | 1.997 | 2.876 | 0.439 |
| Tb927.3.2690 | 4.961 | 26.850 | 1.664 | 5.157 | 4.303 | 1.664 | 2.856 | 0.548 |
| Tb927.11.11660 | 6206.521 | 6674.225 | 2221.212 | 1038.503 | 868.294 | 865.970 | 2.852 | 2.780 |
| Tb927.3.4140 | 27.287 | 72.879 | 6.655 | 0.322 | 7.283 | 22.964 | 2.839 | 0.490 |
| Tb927.7.2670 | 945.118 | 540.842 | 118.132 | 110.232 | 46.675 | 70.888 | 2.832 | 1.179 |
| Tb927.11.14420 | 8210.865 | 6064.339 | 672.187 | 907.643 | 902.721 | 747.157 | 2.831 | 1.173 |
| Tb927.8.2310 | 153.799 | 521.664 | 59.898 | 37.711 | 85.075 | 98.844 | 2.820 | 1.703 |
| Tb927.4.4170 | 1848.065 | 4468.662 | 3465.756 | 575.979 | 632.600 | 700.231 | 2.812 | 4.012 |
| Tb927.7.7230 | 679.691 | 1304.159 | 938.399 | 222.076 | 184.384 | 155.089 | 2.801 | 4.419 |
| Tb927.10.2880 | 66.977 | 191.788 | 81.528 | 37.389 | 21.517 | 24.628 | 2.784 | 2.106 |
| Tb927.2.4110 | 7.442 | 42.193 | 4.991 | 0.645 | 17.545 | 0.333 | 2.773 | 0.371 |
| Tb927.10.6020 | 42.171 | 107.401 | 26.621 | 21.595 | 13.241 | 12.314 | 2.772 | 1.414 |

| | | | | | | | | |
|---|---|---|---|---|---|---|---|---|
| Tb927.10.11960 | 228.217 | 909.075 | 88.183 | 136.984 | 128.771 | 134.455 | 2.769 | 2.516 |
| Tb927.7.1220 | 791.319 | 843.867 | 485.838 | 90.893 | 143.336 | 140.778 | 2.755 | 3.218 |
| Tb927.10.540 | 213.334 | 326.040 | 121.460 | 39.645 | 58.923 | 46.926 | 2.749 | 2.534 |
| Tb927.5.5670 | 114.109 | 84.387 | 29.949 | 4.190 | 24.496 | 8.986 | 2.749 | 0.809 |
| Tb927.11.1020 | 545.737 | 1265.801 | 349.404 | 119.257 | 216.494 | 229.306 | 2.749 | 2.865 |
| Tb927.11.12910 | 607.753 | 506.320 | 259.557 | 74.133 | 90.040 | 63.567 | 2.738 | 2.418 |
| Tb927.1.4910 | 62.016 | 15.343 | 108.149 | 0.967 | 1.655 | 4.327 | 2.730 | 0.746 |
| Tb927.1.1840 | 568.063 | 2182.548 | 816.940 | 347.457 | 284.355 | 363.095 | 2.718 | 4.488 |
| Tb927.6.510 | 148.837 | 448.784 | 81.528 | 64.141 | 78.123 | 63.567 | 2.710 | 2.696 |
| Tb927.10.5470 | 3497.680 | 1591.841 | 1076.497 | 288.473 | 233.708 | 209.670 | 2.706 | 2.086 |
| Tb927.7.5460 | 238.140 | 1162.236 | 93.174 | 132.794 | 174.122 | 242.951 | 2.665 | 2.060 |
| Tb927.4.1170 | 1761.243 | 2067.475 | 1926.714 | 259.142 | 383.003 | 336.470 | 2.664 | 4.633 |
| Tb927.9.12980 | 39.690 | 168.773 | 11.647 | 17.727 | 28.138 | 34.945 | 2.648 | 1.178 |
| Tb927.4.3680 | 2.481 | 256.996 | 3.328 | 25.463 | 43.365 | 54.914 | 2.640 | 1.464 |
| Tb927.10.15280 | 4348.534 | 3421.499 | 3397.539 | 605.633 | 554.807 | 508.866 | 2.620 | 5.215 |
| Tb927.10.6960 | 2274.732 | 1806.644 | 2101.416 | 246.250 | 365.127 | 271.572 | 2.618 | 4.366 |
| Tb927.10.5540 | 7.442 | 11.507 | 1.664 | 0.645 | 0.331 | 4.659 | 2.616 | 0.292 |
| Tb927.1.5260 | 59.535 | 34.522 | 29.949 | 5.479 | 5.296 | 6.323 | 2.599 | 0.946 |
| Tb927.4.3440 | 37.209 | 19.179 | 6.655 | 2.256 | 4.303 | 2.995 | 2.591 | 0.530 |
| Tb927.11.2410 | 6995.359 | 11204.259 | 5520.584 | 1833.980 | 1853.110 | 1935.620 | 2.580 | 5.523 |
| Tb927.3.5220 | 195.969 | 675.094 | 374.361 | 91.216 | 112.219 | 137.117 | 2.572 | 2.468 |
| Tb927.5.5240 | 57.054 | 26.850 | 14.974 | 0.645 | 9.600 | 3.328 | 2.570 | 0.482 |
| Tb927.9.13430 | 367.132 | 870.718 | 88.183 | 120.546 | 149.957 | 174.725 | 2.553 | 1.465 |
| Tb927.4.2430 | 57.054 | 111.237 | 144.753 | 0.645 | 31.779 | 24.628 | 2.548 | 0.544 |
| Tb927.5.3520 | 1679.382 | 1143.057 | 1024.919 | 230.134 | 232.053 | 130.128 | 2.533 | 2.559 |
| Tb927.6.2850 | 76.899 | 145.759 | 24.957 | 25.141 | 35.089 | 15.309 | 2.533 | 1.081 |
| Tb927.9.15330 | 4.961 | 92.058 | 59.898 | 3.223 | 17.214 | 27.290 | 2.533 | 0.538 |
| Tb927.6.880 | 104999.848 | 115932.049 | 68473.214 | 20932.839 | 19615.556 | 20262.104 | 2.516 | 4.306 |
| Tb927.3.5830 | 1356.901 | 1910.209 | 2597.237 | 463.813 | 272.107 | 271.905 | 2.507 | 2.343 |
| Tb927.5.2260 | 2.481 | 34.522 | 3.328 | 0.967 | 6.621 | 10.650 | 2.506 | 0.431 |
| Tb927.2.2240 | 163.721 | 61.372 | 58.234 | 12.570 | 18.538 | 1.331 | 2.505 | 0.633 |
| Tb927.11.14070 | 111.628 | 1304.159 | 1034.902 | 220.787 | 233.046 | 235.629 | 2.505 | 1.031 |
| Tb927.8.5600 | 3899.541 | 3214.368 | 2324.369 | 570.822 | 554.145 | 581.085 | 2.499 | 3.655 |
| Tb927.11.7360 | 3892.099 | 7111.501 | 3712.002 | 1320.208 | 1320.151 | 1190.127 | 2.478 | 5.494 |
| Tb927.9.16070 | 116.589 | 138.087 | 98.166 | 16.116 | 20.193 | 38.273 | 2.474 | 1.373 |
| Tb927.6.400 | 332.404 | 490.977 | 186.349 | 83.158 | 116.192 | 69.224 | 2.455 | 2.104 |
| Tb927.2.5260 | 2.481 | 368.233 | 121.460 | 80.579 | 51.641 | 70.888 | 2.443 | 0.619 |
| Tb927.4.2380 | 5090.240 | 5792.000 | 3189.560 | 945.354 | 1312.537 | 938.523 | 2.443 | 3.165 |
| Tb927.11.16020 | 4470.084 | 4522.363 | 5061.367 | 952.123 | 679.275 | 867.967 | 2.440 | 4.216 |
| Tb927.11.16915 | 91.783 | 356.726 | 11.647 | 85.736 | 46.344 | 65.231 | 2.439 | 0.911 |
| Tb927.8.8230 | 66.977 | 372.069 | 89.847 | 70.587 | 59.586 | 76.546 | 2.433 | 2.411 |
| Tb927.6.4370 | 19.845 | 337.547 | 11.647 | 29.975 | 68.192 | 89.526 | 2.432 | 1.248 |
| Tb927.10.12540 | 1257.676 | 2627.496 | 8051.268 | 440.929 | 484.629 | 543.145 | 2.424 | 1.170 |
| Tb927.9.8350 | 114.109 | 786.331 | 176.366 | 152.456 | 159.226 | 128.132 | 2.423 | 2.827 |
| Tb927.7.1610 | 2768.376 | 2040.625 | 1936.697 | 369.697 | 351.555 | 423.334 | 2.419 | 3.809 |
| Tb927.10.13130 | 12.403 | 157.266 | 124.787 | 20.306 | 31.779 | 36.942 | 2.406 | 0.729 |
| Tb927.10.2030 | 342.326 | 2320.636 | 2216.220 | 414.821 | 513.429 | 397.374 | 2.393 | 1.120 |
| Tb927.11.6420 | 2646.826 | 3812.747 | 1129.740 | 720.377 | 739.192 | 727.189 | 2.387 | 2.303 |
| Tb927.9.8100 | 47.132 | 103.566 | 119.796 | 21.918 | 15.558 | 21.965 | 2.386 | 1.150 |
| Tb927.11.8340 | 32.248 | 95.894 | 21.630 | 50.281 | 2.317 | 2.662 | 2.380 | 0.420 |
| Tb927.7.1550 | 74.419 | 989.626 | 119.796 | 205.960 | 174.122 | 191.033 | 2.378 | 2.813 |
| Tb927.9.11330 | 126.512 | 406.591 | 209.642 | 48.670 | 55.944 | 131.793 | 2.367 | 1.322 |
| Tb927.9.16460 | 39.690 | 99.730 | 169.711 | 0.967 | 29.462 | 28.289 | 2.349 | 0.482 |
| Tb927.1.2550 | 4.961 | 46.029 | 1.664 | 10.636 | 8.607 | 7.987 | 2.342 | 0.603 |
| Tb927.8.8260 | 59.535 | 352.890 | 69.881 | 63.819 | 61.572 | 83.535 | 2.341 | 2.158 |
| Tb927.8.1010 | 24.806 | 928.254 | 81.528 | 136.662 | 192.991 | 219.987 | 2.341 | 1.491 |
| Tb927.8.8120 | 2.481 | 352.890 | 134.770 | 91.538 | 71.503 | 45.928 | 2.341 | 0.558 |
| Tb927.11.15550 | 424.187 | 3022.580 | 615.617 | 768.402 | 533.622 | 498.216 | 2.333 | 2.772 |
| Tb927.11.19410 | 7.442 | 15.343 | 64.889 | 1.289 | 5.959 | 1.997 | 2.316 | 0.395 |
| Tb927.11.7180 | 2371.476 | 4618.257 | 4520.623 | 1004.660 | 876.569 | 907.239 | 2.313 | 2.663 |
| Tb927.3.1110 | 14.884 | 199.460 | 3.328 | 32.554 | 32.441 | 55.912 | 2.307 | 0.982 |
| Tb927.11.2670 | 84.341 | 141.923 | 113.140 | 36.422 | 13.572 | 36.276 | 2.303 | 1.114 |
| Tb927.11.3110 | 399.380 | 1212.101 | 352.732 | 219.497 | 289.321 | 234.963 | 2.290 | 3.283 |
| Tb927.10.10720 | 200.931 | 471.799 | 138.098 | 78.645 | 116.192 | 97.180 | 2.277 | 2.161 |
| Tb927.6.710 | 4122.797 | 1825.822 | 1339.382 | 403.218 | 449.540 | 282.888 | 2.270 | 1.499 |
| Tb927.2.3920 | 39.690 | 153.430 | 68.217 | 18.372 | 53.296 | 23.962 | 2.267 | 0.956 |
| Tb927.4.3800 | 151.318 | 283.846 | 237.928 | 42.546 | 55.613 | 80.540 | 2.253 | 1.599 |
| Tb927.10.10470 | 4.961 | 11.507 | 8.319 | 1.612 | 2.648 | 2.995 | 2.251 | 0.344 |
| Tb927.1.5250 | 106.667 | 42.193 | 44.923 | 7.091 | 8.607 | 10.983 | 2.246 | 0.838 |
| Tb927.8.980 | 52.093 | 11.507 | 1.664 | 0.322 | 5.628 | 1.331 | 2.246 | 0.263 |
| Tb927.3.4990 | 96.744 | 237.817 | 119.796 | 55.438 | 61.572 | 33.947 | 2.241 | 1.571 |
| Tb927.10.15840 | 44.651 | 326.040 | 4.991 | 57.695 | 82.758 | 67.228 | 2.236 | 0.814 |
| Tb927.11.10580 | 19.845 | 34.522 | 76.536 | 1.612 | 9.931 | 10.650 | 2.223 | 0.481 |
| Tb927.10.10580 | 9.922 | 7.672 | 6.655 | 0.967 | 1.324 | 2.662 | 2.217 | 0.297 |
| Tb927.5.1880 | 662.327 | 502.485 | 154.736 | 120.224 | 105.930 | 98.844 | 2.214 | 1.127 |
| Tb927.1.3940 | 166.202 | 421.934 | 193.004 | 50.604 | 103.282 | 120.477 | 2.206 | 1.491 |
| Tb927.10.12180 | 69.457 | 149.595 | 1.664 | 33.521 | 24.165 | 39.604 | 2.206 | 0.482 |
| Tb927.3.3360 | 19.845 | 195.624 | 111.477 | 17.083 | 32.441 | 77.877 | 2.204 | 0.637 |
| Tb927.11.7920 | 2.481 | 57.536 | 4.991 | 8.703 | 20.193 | 8.653 | 2.201 | 0.571 |
| Tb927.6.520 | 89.302 | 184.117 | 34.940 | 31.909 | 31.779 | 56.910 | 2.195 | 1.032 |
| Tb927.3.4400 | 2448.376 | 820.853 | 188.013 | 130.538 | 200.274 | 208.672 | 2.191 | 0.709 |

| | | | | | | | | |
|---|---|---|---|---|---|---|---|---|
| Tb927.10.7740 | 193.489 | 962.776 | 242.919 | 208.861 | 217.156 | 211.667 | 2.179 | 3.005 |
| Tb927.7.2620 | 81.861 | 398.919 | 71.545 | 56.083 | 95.006 | 113.821 | 2.176 | 1.551 |
| Tb927.10.8990 | 4663.573 | 909.075 | 782.000 | 236.258 | 118.840 | 249.274 | 2.174 | 0.910 |
| Tb927.11.11720 | 1557.832 | 4572.227 | 1875.135 | 1240.274 | 745.150 | 1056.004 | 2.173 | 2.636 |
| Tb927.9.8740 | 191.008 | 199.460 | 257.893 | 64.141 | 33.765 | 37.275 | 2.146 | 1.417 |
| Tb927.11.500 | 17.364 | 42.193 | 16.638 | 6.124 | 9.600 | 12.980 | 2.141 | 0.622 |
| Tb927.11.9310 | 2.481 | 30.686 | 34.940 | 5.802 | 8.607 | 6.656 | 2.128 | 0.396 |
| Tb927.10.8010 | 47.132 | 46.029 | 39.932 | 9.025 | 6.952 | 16.308 | 2.097 | 0.698 |
| Tb927.9.12990 | 138.915 | 1845.001 | 692.153 | 571.789 | 353.541 | 370.084 | 2.095 | 0.972 |
| Tb927.4.650 | 436.590 | 460.291 | 239.591 | 130.216 | 87.061 | 106.166 | 2.094 | 1.671 |
| Tb927.2.3265 | 32.248 | 57.536 | 68.217 | 10.636 | 19.862 | 10.650 | 2.069 | 0.711 |
| Tb927.8.8250 | 91.783 | 303.025 | 73.208 | 63.819 | 71.834 | 81.538 | 2.065 | 1.742 |
| Tb927.10.7500 | 4363.417 | 1630.199 | 2039.854 | 466.392 | 350.231 | 358.436 | 2.057 | 1.741 |
| Tb927.8.5030 | 2.481 | 126.580 | 121.460 | 39.000 | 7.945 | 44.596 | 2.052 | 0.370 |
| Tb927.11.14290 | 64.496 | 295.354 | 207.979 | 57.695 | 54.620 | 101.840 | 2.049 | 0.946 |
| Tb927.10.10550 | 7.442 | 7.672 | 6.655 | 2.256 | 1.324 | 1.997 | 2.045 | 0.269 |
| Tb927.10.1250 | 128.992 | 153.430 | 161.391 | 57.050 | 10.593 | 43.931 | 2.044 | 0.732 |
| Tb927.5.690 | 672.249 | 226.310 | 158.064 | 65.430 | 53.958 | 45.262 | 2.044 | 0.922 |
| Tb927.1.2380 | 24.806 | 149.595 | 14.974 | 34.810 | 50.317 | 24.628 | 2.032 | 0.914 |
| Tb927.3.1570 | 334.884 | 2155.698 | 647.229 | 572.756 | 552.821 | 459.277 | 2.029 | 1.892 |
| Tb927.8.5160 | 2120.933 | 1457.589 | 542.408 | 355.837 | 373.734 | 345.789 | 2.024 | 1.110 |
| Tb927.8.2780 | 121.551 | 494.813 | 24.957 | 166.315 | 115.199 | 83.535 | 2.024 | 0.828 |
| Tb927.5.4090 | 7166.522 | 7218.903 | 2234.522 | 2101.503 | 1611.127 | 1690.672 | 2.003 | 1.249 |
| Tb927.6.690 | 99.225 | 345.219 | 54.906 | 75.100 | 72.496 | 111.491 | 1.999 | 1.296 |
| Tb927.7.7360 | 62.016 | 736.466 | 94.838 | 242.060 | 147.640 | 164.741 | 1.995 | 1.592 |
| Tb927.9.7020 | 1840.623 | 1001.134 | 188.013 | 288.796 | 233.708 | 233.299 | 1.990 | 0.685 |
| Tb927.7.3290 | 104.186 | 874.554 | 44.923 | 183.398 | 230.066 | 247.610 | 1.989 | 1.428 |
| Tb927.10.7220 | 1317.211 | 1265.801 | 612.289 | 400.639 | 303.224 | 254.266 | 1.987 | 1.476 |
| Tb927.10.13490 | 39.690 | 280.011 | 14.974 | 44.480 | 64.220 | 103.504 | 1.985 | 0.890 |
| Tb927.11.12400 | 24.806 | 95.894 | 3.328 | 5.802 | 30.786 | 36.276 | 1.981 | 0.419 |
| Tb927.5.2130 | 4276.596 | 4338.246 | 2873.432 | 968.883 | 1223.821 | 1115.244 | 1.976 | 2.418 |
| Tb927.11.10450 | 367.132 | 636.736 | 515.787 | 159.869 | 179.419 | 149.431 | 1.967 | 2.120 |
| Tb927.11.3200 | 2.481 | 249.324 | 41.596 | 81.546 | 57.268 | 52.584 | 1.966 | 0.575 |
| Tb927.1.3860 | 463.877 | 1703.078 | 51.579 | 598.864 | 328.382 | 383.729 | 1.962 | 0.671 |
| Tb927.10.8030 | 34.729 | 184.117 | 34.940 | 56.728 | 49.655 | 35.943 | 1.956 | 1.148 |
| Tb927.5.530 | 2445.895 | 916.747 | 1073.170 | 257.853 | 210.205 | 242.285 | 1.953 | 1.500 |
| Tb927.7.630 | 1786.049 | 575.364 | 146.417 | 110.232 | 139.695 | 199.353 | 1.942 | 0.594 |
| Tb927.8.1530 | 9.922 | 157.266 | 51.579 | 6.446 | 59.917 | 56.578 | 1.940 | 0.433 |
| Tb927.3.5060 | 424.187 | 2443.380 | 613.953 | 745.196 | 532.959 | 632.671 | 1.940 | 2.124 |
| Tb927.10.7940 | 4.961 | 92.058 | 28.285 | 33.199 | 5.628 | 33.281 | 1.937 | 0.419 |
| Tb927.10.6880 | 17.364 | 149.595 | 43.260 | 35.132 | 62.896 | 20.634 | 1.919 | 0.664 |
| Tb927.10.8120 | 3537.370 | 1703.078 | 683.834 | 463.491 | 526.670 | 377.406 | 1.901 | 0.846 |
| Tb927.10.15090 | 29.767 | 176.445 | 38.268 | 55.438 | 44.358 | 41.934 | 1.901 | 1.123 |
| Tb927.10.2330 | 310.078 | 1327.173 | 201.323 | 362.606 | 374.065 | 335.139 | 1.893 | 2.024 |
| Tb927.11.13210 | 749.148 | 2201.727 | 710.455 | 467.359 | 578.311 | 736.174 | 1.890 | 2.099 |
| Tb927.2.3400 | 4.961 | 636.736 | 148.081 | 155.034 | 153.267 | 208.672 | 1.886 | 0.480 |
| Tb927.10.11410 | 215.814 | 1204.429 | 540.744 | 341.333 | 391.609 | 247.277 | 1.882 | 1.196 |
| Tb927.7.700 | 52.093 | 126.580 | 93.174 | 36.744 | 42.041 | 25.626 | 1.863 | 0.905 |
| Tb927.11.2640 | 2.481 | 111.237 | 3.328 | 19.661 | 63.227 | 9.319 | 1.856 | 0.431 |
| Tb927.3.2740 | 4068.223 | 778.660 | 239.591 | 171.472 | 211.860 | 263.585 | 1.852 | 0.520 |
| Tb927.4.4720 | 1312.250 | 2286.114 | 2910.037 | 680.732 | 547.194 | 674.272 | 1.850 | 1.420 |
| Tb927.9.11510 | 181.086 | 118.909 | 108.149 | 57.050 | 40.717 | 2.330 | 1.833 | 0.399 |
| Tb927.9.12430 | 52.093 | 115.073 | 68.217 | 49.637 | 43.034 | 4.992 | 1.821 | 0.452 |
| Tb927.9.8650 | 166.202 | 498.649 | 540.744 | 176.629 | 117.185 | 129.463 | 1.821 | 0.918 |
| Tb927.7.690 | 2721.244 | 95.894 | 219.625 | 15.794 | 41.379 | 24.295 | 1.820 | 0.492 |
| Tb927.10.11890 | 191.008 | 199.460 | 129.779 | 66.075 | 54.951 | 49.589 | 1.810 | 1.242 |
| Tb927.10.14900 | 2.481 | 118.909 | 93.174 | 17.405 | 32.110 | 52.251 | 1.810 | 0.345 |
| Tb927.10.10500 | 2.481 | 7.672 | 11.647 | 2.256 | 1.986 | 2.330 | 1.808 | 0.211 |
| Tb927.8.5180 | 59.535 | 379.740 | 183.021 | 99.596 | 143.336 | 82.537 | 1.807 | 0.853 |
| Tb927.10.10560 | 7.442 | 7.672 | 1.664 | 1.612 | 2.317 | 2.662 | 1.804 | 0.197 |
| Tb927.10.8100 | 24.806 | 30.686 | 79.864 | 16.760 | 3.641 | 5.991 | 1.802 | 0.385 |
| Tb927.8.4100 | 2.481 | 26.850 | 209.642 | 2.901 | 7.945 | 12.314 | 1.799 | 0.266 |
| Tb927.10.3170 | 66.977 | 663.587 | 11.647 | 201.770 | 211.198 | 163.077 | 1.789 | 0.736 |
| Tb927.10.7400 | 4050.859 | 2224.742 | 4958.210 | 641.732 | 656.103 | 640.325 | 1.784 | 2.527 |
| Tb927.9.11830 | 828.528 | 452.620 | 713.783 | 136.662 | 127.447 | 130.461 | 1.783 | 2.075 |
| Tb927.10.1630 | 62.016 | 184.117 | 144.753 | 39.967 | 77.130 | 43.598 | 1.781 | 0.780 |
| Tb927.4.1720 | 456.435 | 767.152 | 8.319 | 238.836 | 178.757 | 257.595 | 1.769 | 0.373 |
| Tb927.11.9040 | 22.326 | 53.701 | 36.604 | 6.446 | 9.269 | 31.617 | 1.767 | 0.407 |
| Tb927.11.11370 | 2755.973 | 809.346 | 1232.897 | 285.895 | 190.343 | 240.954 | 1.759 | 1.197 |
| Tb927.3.2100 | 39.690 | 134.252 | 124.787 | 16.116 | 51.972 | 50.920 | 1.759 | 0.551 |
| Tb927.7.5100 | 66.977 | 375.905 | 4.991 | 86.381 | 89.378 | 158.084 | 1.756 | 0.485 |
| Tb927.11.10340 | 79.380 | 46.029 | 129.779 | 18.050 | 0.662 | 22.298 | 1.751 | 0.320 |
| Tb927.4.5210 | 32.248 | 46.029 | 4.991 | 19.017 | 10.262 | 11.981 | 1.743 | 0.374 |
| Tb927.2.2360 | 52.093 | 161.102 | 13.311 | 30.942 | 42.703 | 70.888 | 1.742 | 0.574 |
| Tb927.11.7420 | 158.760 | 724.959 | 234.600 | 189.522 | 277.735 | 185.375 | 1.737 | 1.355 |
| Tb927.9.12000 | 121.551 | 187.952 | 109.813 | 52.215 | 61.241 | 55.912 | 1.735 | 1.242 |
| Tb927.8.7370 | 312.559 | 329.875 | 249.574 | 48.992 | 126.454 | 123.139 | 1.729 | 0.905 |
| Tb927.11.1320 | 49.612 | 118.909 | 16.638 | 65.108 | 24.165 | 18.637 | 1.725 | 0.483 |
| Tb927.11.14705 | 1418.917 | 1791.301 | 326.110 | 582.426 | 526.008 | 520.847 | 1.722 | 0.795 |
| Tb927.11.1150 | 1550.390 | 909.075 | 1034.902 | 343.267 | 182.067 | 301.525 | 1.722 | 1.269 |
| Tb927.3.5020 | 99.225 | 433.441 | 166.383 | 174.051 | 129.433 | 91.855 | 1.718 | 1.041 |

| | | | | | | | | |
|---|---|---|---|---|---|---|---|---|
| Tb927.3.3090 | 2.481 | 26.850 | 1.664 | 1.612 | 10.924 | 11.981 | 1.716 | 0.250 |
| Tb927.9.9400 | 24.806 | 84.387 | 51.579 | 2.256 | 5.296 | 69.557 | 1.715 | 0.262 |
| Tb927.7.2650 | 9.922 | 26.850 | 4.991 | 4.512 | 18.207 | 1.997 | 1.705 | 0.254 |
| Tb927.10.11460 | 4.961 | 26.850 | 14.974 | 23.851 | 0.662 | 0.333 | 1.696 | 0.171 |
| Tb927.4.5110 | 12.403 | 23.015 | 59.898 | 8.703 | 2.648 | 9.984 | 1.694 | 0.312 |
| Tb927.8.8030 | 39.690 | 30.686 | 13.311 | 2.256 | 11.586 | 14.644 | 1.693 | 0.310 |
| Tb927.11.16770 | 66.977 | 145.759 | 1.664 | 25.785 | 74.482 | 35.943 | 1.683 | 0.312 |
| Tb927.10.7205 | 84.341 | 199.460 | 26.621 | 43.190 | 73.489 | 70.223 | 1.679 | 0.659 |
| Tb927.8.1860 | 605.272 | 2017.610 | 800.302 | 642.054 | 608.103 | 649.977 | 1.672 | 1.956 |
| Tb927.3.4870 | 4.961 | 387.412 | 133.106 | 111.844 | 157.902 | 96.848 | 1.665 | 0.390 |
| Tb927.9.9310 | 1175.816 | 3041.759 | 808.621 | 885.403 | 907.024 | 1087.621 | 1.664 | 1.730 |
| Tb927.11.13350 | 429.148 | 494.813 | 133.106 | 151.489 | 161.543 | 155.755 | 1.663 | 0.830 |
| Tb927.1.2340 | 22.326 | 122.744 | 21.630 | 39.000 | 50.317 | 27.290 | 1.659 | 0.696 |
| Tb927.10.8880 | 14.884 | 7.672 | 19.966 | 0.322 | 1.655 | 5.325 | 1.657 | 0.190 |
| Tb927.9.8130 | 22.326 | 65.208 | 108.149 | 24.174 | 15.227 | 22.631 | 1.657 | 0.459 |
| Tb927.3.1440 | 2093.647 | 1948.567 | 3918.317 | 794.188 | 426.037 | 635.999 | 1.655 | 1.123 |
| Tb927.8.2410 | 74.419 | 195.624 | 249.574 | 31.265 | 82.096 | 73.551 | 1.651 | 0.584 |
| Tb927.1.1100 | 230.698 | 199.460 | 29.949 | 75.422 | 53.958 | 62.568 | 1.640 | 0.484 |
| Tb927.1.380 | 17.364 | 30.686 | 21.630 | 5.157 | 14.565 | 9.984 | 1.632 | 0.369 |
| Tb927.4.2620 | 17.364 | 398.919 | 199.659 | 155.679 | 161.212 | 74.882 | 1.611 | 0.427 |
| Tb927.10.9860 | 49.612 | 38.358 | 69.881 | 25.141 | 7.614 | 4.992 | 1.608 | 0.368 |
| Tb927.10.12970 | 1232.870 | 1077.849 | 197.996 | 429.970 | 278.397 | 361.098 | 1.596 | 0.574 |
| Tb927.7.3670 | 1225.428 | 1223.608 | 495.821 | 367.441 | 406.837 | 444.301 | 1.591 | 0.992 |
| Tb927.11.11460 | 2.481 | 218.638 | 3.328 | 109.265 | 49.324 | 59.573 | 1.588 | 0.629 |
| Tb927.11.9510 | 74.419 | 843.867 | 1069.842 | 234.969 | 333.679 | 275.233 | 1.585 | 0.427 |
| Tb927.4.1660 | 109.147 | 161.102 | 8.319 | 38.678 | 59.586 | 62.901 | 1.584 | 0.376 |
| Tb927.10.10610 | 101.706 | 329.875 | 8.319 | 168.894 | 93.020 | 68.892 | 1.581 | 0.399 |
| Tb927.7.7500 | 17.364 | 260.832 | 79.864 | 124.736 | 67.530 | 70.556 | 1.574 | 0.540 |
| Tb927.10.15110 | 42.171 | 145.759 | 44.923 | 50.926 | 52.303 | 43.931 | 1.571 | 0.854 |
| Tb927.8.7580 | 19.845 | 207.131 | 103.157 | 99.273 | 57.268 | 52.584 | 1.571 | 0.493 |
| Tb927.11.16910 | 265.427 | 567.693 | 81.528 | 192.745 | 178.426 | 202.681 | 1.569 | 0.752 |
| Tb927.10.15550 | 344.807 | 2435.708 | 956.702 | 895.717 | 711.385 | 873.625 | 1.559 | 0.898 |
| Tb927.4.2660 | 146.357 | 283.846 | 81.528 | 63.174 | 118.509 | 107.497 | 1.558 | 0.793 |
| Tb927.11.8250 | 126.512 | 199.460 | 347.740 | 55.761 | 51.641 | 96.515 | 1.553 | 0.644 |
| Tb927.10.10570 | 4.961 | 7.672 | 13.311 | 3.223 | 1.986 | 2.662 | 1.547 | 0.189 |
| Tb927.5.470 | 4.961 | 57.536 | 14.974 | 18.050 | 29.462 | 11.648 | 1.545 | 0.368 |
| Tb927.3.3820 | 146.357 | 218.638 | 199.659 | 51.893 | 95.006 | 80.207 | 1.530 | 0.857 |
| Tb927.7.1170 | 126.512 | 287.682 | 113.140 | 102.497 | 117.516 | 79.209 | 1.528 | 1.037 |
| Tb927.6.3490 | 47.132 | 176.445 | 23.294 | 42.546 | 64.220 | 77.545 | 1.522 | 0.643 |
| Tb927.9.2560 | 173.644 | 111.237 | 98.166 | 17.083 | 66.537 | 32.615 | 1.522 | 0.492 |
| Tb927.10.15100 | 19.845 | 153.430 | 24.957 | 56.405 | 57.268 | 47.592 | 1.513 | 0.749 |
| Tb927.4.3650 | 42.171 | 107.401 | 108.149 | 43.513 | 47.668 | 21.965 | 1.510 | 0.513 |
| Tb927.5.2600 | 7.442 | 625.229 | 13.311 | 267.523 | 224.770 | 169.067 | 1.504 | 0.953 |
| Tb927.7.2630 | 2778.299 | 1603.348 | 432.596 | 675.898 | 557.456 | 466.599 | 1.501 | 0.528 |
| Tb927.1.2360 | 17.364 | 111.237 | 21.630 | 42.546 | 47.999 | 27.623 | 1.498 | 0.587 |
| Tb927.6.4260 | 64.496 | 230.146 | 144.753 | 63.174 | 105.599 | 78.543 | 1.481 | 0.677 |
| Tb927.3.2450 | 2.481 | 7.672 | 56.570 | 0.322 | 7.614 | 0.333 | 1.477 | 0.135 |
| Tb927.8.4480 | 74.419 | 84.387 | 138.098 | 40.290 | 45.020 | 6.323 | 1.466 | 0.356 |
| Tb927.7.4150 | 5005.899 | 993.462 | 2725.352 | 482.185 | 323.748 | 273.902 | 1.465 | 0.939 |
| Tb927.3.1100 | 64.496 | 210.967 | 6.655 | 111.199 | 70.179 | 48.590 | 1.460 | 0.365 |
| Tb927.5.670 | 2.481 | 145.759 | 31.613 | 53.182 | 57.930 | 47.925 | 1.459 | 0.378 |
| Tb927.11.11360 | 2641.864 | 740.302 | 1211.267 | 350.680 | 211.529 | 245.613 | 1.459 | 0.846 |
| Tb927.11.15255 | 81.861 | 207.131 | 93.174 | 75.422 | 79.116 | 71.554 | 1.459 | 0.953 |
| Tb927.1.650 | 71.938 | 264.668 | 31.613 | 67.042 | 136.716 | 85.199 | 1.458 | 0.613 |
| Tb927.10.1550 | 2.481 | 164.938 | 1.664 | 31.909 | 65.875 | 82.870 | 1.454 | 0.482 |
| Tb927.3.4330 | 2.481 | 15.343 | 1.664 | 1.934 | 9.269 | 5.658 | 1.449 | 0.178 |
| Tb927.11.605 | 434.109 | 636.736 | 123.123 | 258.498 | 218.480 | 225.978 | 1.442 | 0.638 |
| Tb927.8.3040 | 357.210 | 118.909 | 154.736 | 55.116 | 45.682 | 30.618 | 1.441 | 0.612 |
| Tb927.11.8030 | 260.466 | 349.054 | 3.328 | 133.117 | 104.275 | 148.433 | 1.440 | 0.258 |
| Tb927.7.6250 | 2440.934 | 889.897 | 2620.530 | 315.548 | 296.935 | 376.075 | 1.433 | 1.497 |
| Tb927.10.12730 | 47.132 | 57.536 | 14.974 | 24.818 | 8.938 | 30.286 | 1.430 | 0.327 |
| Tb927.11.4320 | 99.225 | 287.682 | 78.200 | 137.951 | 74.482 | 107.830 | 1.430 | 0.780 |
| Tb927.10.1490 | 1066.668 | 1971.581 | 2284.437 | 660.104 | 747.798 | 790.090 | 1.428 | 0.955 |
| Tb927.6.4040 | 186.047 | 387.412 | 39.932 | 168.894 | 125.461 | 138.449 | 1.425 | 0.517 |
| Tb927.7.2950 | 69.457 | 111.237 | 84.855 | 19.339 | 14.896 | 90.191 | 1.423 | 0.338 |
| Tb927.8.5630 | 52.093 | 207.131 | 294.498 | 45.124 | 119.833 | 66.895 | 1.422 | 0.402 |
| Tb927.10.5890 | 776.435 | 613.722 | 580.676 | 287.829 | 209.211 | 190.034 | 1.422 | 1.079 |
| Tb927.4.830 | 1128.684 | 368.233 | 499.149 | 145.365 | 128.109 | 139.114 | 1.421 | 0.830 |
| Tb927.11.11250 | 520.931 | 770.988 | 287.842 | 284.283 | 359.168 | 220.985 | 1.420 | 0.890 |
| Tb927.1.2400 | 17.364 | 103.566 | 14.974 | 41.901 | 46.344 | 27.956 | 1.419 | 0.534 |
| Tb927.11.7070 | 62.016 | 272.339 | 153.072 | 140.852 | 54.289 | 110.493 | 1.419 | 0.538 |
| Tb927.11.4850 | 94.264 | 537.007 | 166.383 | 177.274 | 160.881 | 264.916 | 1.418 | 0.813 |
| Tb927.2.650 | 14.884 | 26.850 | 1.664 | 15.794 | 0.993 | 13.645 | 1.404 | 0.168 |
| Tb927.11.14200 | 39.690 | 126.580 | 41.596 | 26.752 | 62.234 | 55.246 | 1.397 | 0.524 |
| Tb927.10.10160 | 47.132 | 306.861 | 133.106 | 113.133 | 119.502 | 117.149 | 1.396 | 0.638 |
| Tb927.8.2430 | 131.473 | 629.065 | 146.417 | 213.696 | 214.508 | 289.544 | 1.395 | 1.089 |
| Tb927.10.14820 | 7.442 | 19.179 | 8.319 | 11.926 | 4.634 | 5.325 | 1.394 | 0.222 |
| Tb927.3.4300 | 4.961 | 15.343 | 1.664 | 1.612 | 10.262 | 5.658 | 1.393 | 0.166 |
| Tb927.5.800 | 143.876 | 95.894 | 227.945 | 40.290 | 32.441 | 36.942 | 1.391 | 0.700 |
| Tb927.9.8240 | 52.093 | 95.894 | 53.243 | 18.372 | 27.807 | 63.567 | 1.390 | 0.416 |
| Tb927.10.13770 | 912.870 | 640.572 | 692.153 | 313.614 | 210.536 | 210.003 | 1.388 | 1.032 |

| | | | | | | | | |
|---|---|---|---|---|---|---|---|---|
| Tb927.5.3510 | 3998.766 | 3164.503 | 772.017 | 1103.934 | 1325.116 | 1203.439 | 1.386 | 0.528 |
| Tb927.4.1520 | 37.209 | 141.923 | 71.545 | 56.083 | 53.296 | 53.582 | 1.386 | 0.628 |
| Tb927.10.12660 | 1547.909 | 1975.417 | 813.612 | 892.172 | 684.903 | 691.578 | 1.385 | 0.958 |
| Tb927.3.5540 | 136.434 | 253.160 | 118.132 | 83.802 | 114.537 | 93.187 | 1.381 | 0.896 |
| Tb927.9.15240 | 9.922 | 46.029 | 4.991 | 24.818 | 6.290 | 21.965 | 1.379 | 0.271 |
| Tb927.10.10460 | 2.481 | 7.672 | 4.991 | 3.223 | 0.993 | 4.659 | 1.375 | 0.141 |
| Tb927.10.14010 | 12.403 | 149.595 | 48.251 | 29.331 | 64.220 | 79.541 | 1.375 | 0.391 |
| Tb927.8.2020 | 99.225 | 115.073 | 43.260 | 49.637 | 43.034 | 40.936 | 1.369 | 0.546 |
| Tb927.7.5700 | 210.853 | 571.528 | 420.949 | 160.836 | 242.977 | 260.590 | 1.368 | 0.750 |
| Tb927.6.910 | 2371.476 | 364.397 | 1118.093 | 196.935 | 125.130 | 102.172 | 1.366 | 0.694 |
| Tb927.10.10120 | 7.442 | 130.416 | 136.434 | 43.513 | 80.109 | 28.289 | 1.365 | 0.264 |
| Tb927.2.6220 | 52.093 | 199.460 | 51.579 | 119.579 | 51.310 | 61.570 | 1.364 | 0.563 |
| Tb927.4.960 | 104.186 | 141.923 | 69.881 | 49.637 | 49.324 | 67.560 | 1.354 | 0.655 |
| Tb927.11.3270 | 19.845 | 88.223 | 34.940 | 12.570 | 32.772 | 58.242 | 1.354 | 0.335 |
| Tb927.1.5150 | 131.473 | 456.456 | 116.468 | 204.349 | 179.419 | 152.094 | 1.354 | 1.003 |
| Tb927.11.1810 | 1051.785 | 675.094 | 2083.114 | 235.613 | 280.714 | 276.232 | 1.354 | 0.895 |
| Tb927.5.3570 | 1232.870 | 1150.728 | 1281.148 | 458.012 | 454.836 | 438.310 | 1.353 | 1.476 |
| Tb927.7.2050 | 57.054 | 42.193 | 1.664 | 14.504 | 15.889 | 19.303 | 1.349 | 0.202 |
| Tb927.6.2240 | 419.225 | 724.959 | 432.596 | 343.912 | 267.142 | 242.951 | 1.349 | 1.116 |
| Tb927.10.11330 | 528.373 | 291.518 | 106.485 | 111.844 | 99.309 | 133.457 | 1.344 | 0.457 |
| Tb927.9.7100 | 141.396 | 168.773 | 4.991 | 55.438 | 57.930 | 86.530 | 1.341 | 0.257 |
| Tb927.11.11730 | 79.380 | 92.058 | 86.519 | 51.248 | 20.855 | 36.942 | 1.340 | 0.489 |
| Tb927.2.3910 | 16838.475 | 303.025 | 26008.973 | 113.133 | 131.088 | 115.152 | 1.339 | 1.095 |
| Tb927.11.4130 | 1642.173 | 2113.504 | 1455.850 | 749.708 | 924.900 | 850.328 | 1.328 | 1.354 |
| Tb927.4.5300 | 12.403 | 19.179 | 1.664 | 8.058 | 9.269 | 5.658 | 1.324 | 0.185 |
| Tb927.4.1220 | 2.481 | 107.401 | 49.915 | 60.595 | 35.420 | 33.947 | 1.310 | 0.258 |
| Tb927.9.13020 | 59.535 | 364.397 | 8.319 | 179.853 | 127.778 | 134.788 | 1.305 | 0.400 |
| Tb927.11.9670 | 156.279 | 406.591 | 43.260 | 126.026 | 208.218 | 159.416 | 1.305 | 0.494 |
| Tb927.11.2350 | 215.814 | 226.310 | 212.970 | 82.835 | 131.750 | 60.904 | 1.301 | 0.638 |
| Tb927.8.2450 | 59.535 | 318.368 | 73.208 | 128.604 | 128.109 | 131.793 | 1.298 | 0.876 |
| Tb927.11.6260 | 2.481 | 103.566 | 4.991 | 22.562 | 48.662 | 55.246 | 1.297 | 0.365 |
| Tb927.6.2500 | 4.961 | 38.358 | 34.940 | 17.405 | 12.248 | 17.306 | 1.293 | 0.245 |
| Tb927.11.14010 | 171.163 | 230.146 | 159.728 | 147.621 | 83.420 | 53.582 | 1.278 | 0.534 |
| Tb927.3.2660 | 652.404 | 843.867 | 91.511 | 396.772 | 358.175 | 289.211 | 1.278 | 0.390 |
| Tb927.6.2940 | 2889.927 | 2746.405 | 1229.570 | 1315.696 | 1158.276 | 928.871 | 1.276 | 0.709 |
| Tb927.10.1020 | 79.380 | 226.310 | 69.881 | 110.877 | 52.634 | 117.149 | 1.274 | 0.552 |
| Tb927.11.8940 | 104.186 | 537.007 | 111.477 | 124.414 | 255.556 | 286.216 | 1.274 | 0.636 |
| Tb927.7.6810 | 166.202 | 326.040 | 154.736 | 88.315 | 186.039 | 130.461 | 1.273 | 0.653 |
| Tb927.11.10610 | 42.171 | 253.160 | 3.328 | 100.885 | 106.261 | 107.497 | 1.271 | 0.326 |
| Tb927.3.2840 | 64.496 | 149.595 | 68.217 | 115.389 | 37.406 | 33.281 | 1.270 | 0.378 |
| Tb927.8.1740 | 143.876 | 264.668 | 124.787 | 125.703 | 107.585 | 96.515 | 1.267 | 0.812 |
| Tb927.11.3030 | 119.070 | 333.711 | 68.217 | 165.348 | 144.660 | 106.499 | 1.265 | 0.659 |
| Tb927.9.6150 | 7.442 | 207.131 | 103.157 | 84.769 | 91.033 | 83.202 | 1.263 | 0.293 |
| Tb927.8.6140 | 42.171 | 283.846 | 277.859 | 158.580 | 73.820 | 125.136 | 1.252 | 0.342 |
| Tb927.5.4110 | 17.364 | 134.252 | 118.132 | 90.893 | 31.448 | 47.259 | 1.248 | 0.288 |
| Tb927.2.4780 | 94.264 | 460.291 | 1.664 | 186.621 | 158.895 | 239.290 | 1.240 | 0.232 |
| Tb927.9.12690 | 163.721 | 724.959 | 2598.901 | 246.250 | 284.355 | 391.051 | 1.239 | 0.292 |
| Tb927.9.3390 | 34.729 | 122.744 | 16.638 | 54.794 | 82.096 | 19.303 | 1.237 | 0.320 |
| Tb927.8.3340 | 39.690 | 471.799 | 271.204 | 127.637 | 278.728 | 194.361 | 1.236 | 0.345 |
| Tb927.10.10530 | 7.442 | 3.836 | 3.328 | 2.901 | 0.331 | 1.664 | 1.232 | 0.099 |
| Tb927.10.14740 | 44.651 | 26.850 | 29.949 | 5.479 | 10.924 | 17.972 | 1.229 | 0.258 |
| Tb927.1.2000 | 24.806 | 141.923 | 1.664 | 85.092 | 51.972 | 45.928 | 1.218 | 0.269 |
| Tb927.9.1950 | 292.714 | 287.682 | 316.127 | 153.423 | 98.978 | 119.479 | 1.215 | 0.762 |
| Tb927.9.7770 | 548.218 | 924.418 | 1159.689 | 414.821 | 421.733 | 362.429 | 1.210 | 0.705 |
| Tb927.5.4410 | 14.884 | 49.865 | 19.966 | 11.281 | 26.813 | 26.625 | 1.209 | 0.292 |
| Tb927.8.3390 | 200.931 | 122.744 | 3.328 | 50.926 | 48.993 | 60.904 | 1.195 | 0.189 |
| Tb927.11.10180 | 1302.328 | 372.069 | 356.059 | 185.332 | 142.343 | 160.081 | 1.194 | 0.466 |
| Tb927.2.4530 | 32.248 | 122.744 | 34.940 | 65.430 | 52.303 | 43.265 | 1.193 | 0.494 |
| Tb927.10.8170 | 2.481 | 233.981 | 4.991 | 110.232 | 109.240 | 87.862 | 1.192 | 0.548 |
| Tb927.3.1490 | 59.535 | 111.237 | 138.098 | 13.215 | 31.448 | 101.840 | 1.188 | 0.255 |
| Tb927.6.2950 | 163.721 | 214.803 | 123.123 | 113.133 | 68.854 | 101.174 | 1.186 | 0.609 |
| Tb927.9.5320 | 7.442 | 34.522 | 4.991 | 20.628 | 13.903 | 11.316 | 1.175 | 0.237 |
| Tb927.3.2950 | 22.326 | 34.522 | 6.655 | 24.818 | 14.896 | 6.323 | 1.169 | 0.198 |
| Tb927.2.3440 | 205.892 | 287.682 | 19.966 | 180.497 | 114.868 | 88.860 | 1.167 | 0.271 |
| Tb927.1.2970 | 161.241 | 195.624 | 6.655 | 84.447 | 75.144 | 102.172 | 1.165 | 0.219 |
| Tb927.7.3030 | 401.861 | 529.335 | 98.166 | 245.605 | 226.756 | 238.624 | 1.159 | 0.425 |
| Tb927.7.6380 | 69.457 | 107.401 | 39.932 | 11.603 | 54.951 | 78.543 | 1.151 | 0.260 |
| Tb927.9.4895 | 173.644 | 184.117 | 901.795 | 75.422 | 95.999 | 77.545 | 1.150 | 0.358 |
| Tb927.10.16140 | 34.729 | 65.208 | 84.855 | 29.008 | 35.089 | 24.628 | 1.141 | 0.343 |
| Tb927.6.4810 | 22.326 | 141.923 | 9.983 | 98.307 | 45.020 | 50.254 | 1.137 | 0.352 |
| Tb927.5.2360 | 37.209 | 141.923 | 1.664 | 42.868 | 73.820 | 77.212 | 1.135 | 0.216 |
| Tb927.11.16920 | 4078.146 | 2884.492 | 4974.848 | 1311.505 | 1186.414 | 1446.057 | 1.134 | 1.040 |
| Tb927.2.2230 | 4.961 | 126.580 | 14.974 | 33.199 | 104.937 | 35.278 | 1.131 | 0.270 |
| Tb927.3.2380 | 104.186 | 291.518 | 51.579 | 98.951 | 149.295 | 152.427 | 1.126 | 0.502 |
| Tb927.8.4140 | 49.612 | 256.996 | 124.787 | 124.092 | 117.847 | 111.491 | 1.125 | 0.481 |
| Tb927.1.1230 | 133.954 | 253.160 | 23.294 | 136.018 | 86.730 | 125.469 | 1.125 | 0.314 |
| Tb927.10.14300 | 116.589 | 502.485 | 608.961 | 219.497 | 270.121 | 202.681 | 1.123 | 0.359 |
| Tb927.8.6930 | 2.481 | 65.208 | 6.655 | 35.132 | 27.476 | 27.290 | 1.122 | 0.292 |
| Tb927.1.4780 | 12.403 | 134.252 | 91.511 | 49.959 | 92.358 | 44.264 | 1.110 | 0.253 |
| Tb927.11.5390 | 2.481 | 122.744 | 49.915 | 98.307 | 44.358 | 27.956 | 1.110 | 0.190 |
| Tb927.11.3220 | 411.784 | 487.142 | 737.076 | 236.903 | 201.267 | 241.287 | 1.105 | 0.653 |

| | | | | | | | | |
|---|---|---|---|---|---|---|---|---|
| Tb927.2.2590 | 59.535 | 191.788 | 69.881 | 68.009 | 83.751 | 116.150 | 1.103 | 0.502 |
| Tb927.2.2670 | 39.690 | 138.087 | 69.881 | 84.447 | 57.930 | 50.587 | 1.102 | 0.419 |
| Tb927.4.4470 | 2820.469 | 3482.871 | 2563.960 | 1552.276 | 1541.279 | 1795.840 | 1.096 | 1.042 |
| Tb927.11.5270 | 19.845 | 214.803 | 24.957 | 158.902 | 93.682 | 50.254 | 1.089 | 0.355 |
| Tb927.11.5190 | 2341.709 | 817.017 | 326.110 | 426.425 | 324.079 | 405.362 | 1.084 | 0.310 |
| Tb927.10.5750 | 62.016 | 241.653 | 93.174 | 114.745 | 113.213 | 114.486 | 1.082 | 0.585 |
| Tb927.7.4220 | 64.496 | 287.682 | 64.889 | 174.373 | 116.523 | 117.149 | 1.081 | 0.567 |
| Tb927.5.1540 | 3041.245 | 2431.873 | 2979.918 | 1096.520 | 1134.442 | 1223.407 | 1.079 | 1.054 |
| Tb927.7.4920 | 2.481 | 92.058 | 1.664 | 35.777 | 45.020 | 50.254 | 1.075 | 0.316 |
| Tb927.9.4050 | 79.380 | 84.387 | 9.983 | 24.496 | 85.075 | 10.983 | 1.070 | 0.171 |
| Tb927.9.4450 | 1111.320 | 1484.440 | 1217.923 | 879.601 | 702.778 | 539.484 | 1.070 | 0.743 |
| Tb927.3.1150 | 1513.181 | 1131.550 | 3104.705 | 476.706 | 556.132 | 586.077 | 1.068 | 0.611 |
| Tb927.11.1350 | 4.961 | 26.850 | 3.328 | 1.934 | 21.848 | 14.644 | 1.068 | 0.141 |
| Tb927.7.2990 | 374.574 | 506.320 | 96.502 | 257.531 | 237.349 | 231.635 | 1.064 | 0.383 |
| Tb927.9.15080 | 582.947 | 909.075 | 2585.590 | 458.656 | 422.726 | 423.666 | 1.063 | 0.377 |
| Tb927.10.14140 | 74.419 | 372.069 | 464.208 | 210.150 | 157.240 | 168.069 | 1.060 | 0.301 |
| Tb927.6.2920 | 62.016 | 126.580 | 11.647 | 52.215 | 61.572 | 68.559 | 1.058 | 0.273 |
| Tb927.1.4100 | 652.404 | 1354.024 | 735.412 | 743.906 | 637.234 | 569.437 | 1.058 | 0.854 |
| Tb927.2.2530 | 84.341 | 199.460 | 357.723 | 80.901 | 117.185 | 89.526 | 1.057 | 0.327 |
| Tb927.11.7210 | 4269.154 | 3866.447 | 3459.100 | 1916.816 | 1808.090 | 1862.402 | 1.054 | 0.971 |
| Tb927.9.9610 | 208.372 | 115.073 | 11.647 | 60.595 | 58.923 | 46.926 | 1.052 | 0.193 |
| Tb927.7.6340 | 71.938 | 640.572 | 3.328 | 330.374 | 318.783 | 279.560 | 1.049 | 0.230 |
| Tb927.9.4630 | 148.837 | 498.649 | 306.145 | 236.903 | 222.453 | 264.584 | 1.047 | 0.543 |
| Tb927.11.9100 | 491.164 | 1323.338 | 341.085 | 587.905 | 666.696 | 667.616 | 1.046 | 0.766 |
| Tb927.8.5330 | 79.380 | 387.412 | 121.460 | 256.242 | 146.647 | 160.747 | 1.044 | 0.495 |
| Tb927.4.4960 | 126.512 | 272.339 | 23.294 | 69.620 | 148.964 | 178.386 | 1.041 | 0.265 |
| Tb927.9.1400 | 4.961 | 95.894 | 134.770 | 61.885 | 44.689 | 33.281 | 1.040 | 0.172 |
| Tb927.11.167 | 79.380 | 184.117 | 13.311 | 143.108 | 64.551 | 61.570 | 1.037 | 0.244 |
| Tb927.4.1470 | 6092.412 | 9136.783 | 5214.440 | 4759.324 | 4259.372 | 4342.830 | 1.037 | 0.975 |
| Tb927.5.2240 | 9.922 | 11.507 | 1.664 | 3.223 | 6.290 | 7.322 | 1.036 | 0.119 |
| Tb927.11.9560 | 917.831 | 1123.878 | 1573.982 | 503.781 | 568.380 | 576.426 | 1.032 | 0.662 |
| Tb927.4.4240 | 17.364 | 23.015 | 16.638 | 1.612 | 20.855 | 11.316 | 1.032 | 0.142 |
| Tb927.1.780 | 64.496 | 283.846 | 89.847 | 154.067 | 141.681 | 122.141 | 1.027 | 0.560 |
| Tb927.9.1660 | 7.442 | 76.715 | 44.923 | 51.248 | 27.145 | 34.612 | 1.026 | 0.216 |
| Tb927.8.5190 | 255.504 | 149.595 | 19.966 | 50.604 | 91.696 | 78.210 | 1.025 | 0.203 |
| Tb927.7.5945 | 4.961 | 241.653 | 377.689 | 107.009 | 120.495 | 128.797 | 1.025 | 0.160 |
| Tb927.11.3080 | 166.202 | 157.266 | 1.664 | 80.257 | 79.778 | 71.887 | 1.025 | 0.154 |
| Tb927.9.7670 | 84.341 | 153.430 | 23.294 | 79.612 | 80.109 | 66.562 | 1.024 | 0.314 |
| Tb927.9.5390 | 22.326 | 53.701 | 36.604 | 26.752 | 16.221 | 36.276 | 1.024 | 0.258 |
| Tb927.1.1540 | 76.899 | 95.894 | 8.319 | 47.703 | 59.586 | 34.279 | 1.023 | 0.203 |
| Tb927.3.5350 | 253.024 | 391.248 | 252.902 | 156.646 | 225.432 | 197.356 | 1.018 | 0.637 |
| Tb927.3.3770 | 2217.678 | 233.981 | 2128.037 | 134.084 | 98.316 | 114.154 | 1.018 | 0.725 |
| Tb927.5.1580 | 12.403 | 210.967 | 14.974 | 103.464 | 97.985 | 111.158 | 1.018 | 0.482 |
| Tb927.10.12700 | 518.450 | 832.360 | 222.953 | 401.606 | 436.298 | 395.710 | 1.017 | 0.504 |
| Tb927.3.3290 | 37.209 | 38.358 | 28.285 | 7.736 | 19.862 | 29.620 | 1.008 | 0.202 |
| Tb927.6.2610 | 52.093 | 76.715 | 113.140 | 48.025 | 46.013 | 20.634 | 1.005 | 0.278 |
| Tb927.1.40 | 176.124 | 479.470 | 36.604 | 292.019 | 255.887 | 169.400 | 1.004 | 0.302 |
| Tb927.4.4260 | 17.364 | 19.179 | 18.302 | 3.868 | 14.565 | 10.317 | 1.001 | 0.158 |
| Tb927.11.4350 | 27.287 | 115.073 | 1.664 | 48.992 | 65.875 | 58.242 | 0.996 | 0.196 |
| Tb927.10.11670 | 203.411 | 326.040 | 459.217 | 151.811 | 158.233 | 180.716 | 0.995 | 0.455 |
| Tb927.4.4280 | 19.845 | 23.015 | 8.319 | 2.901 | 16.883 | 14.976 | 0.990 | 0.143 |
| Tb927.7.5360 | 14.884 | 138.087 | 141.425 | 32.232 | 76.799 | 100.176 | 0.986 | 0.190 |
| Tb927.4.5080 | 19.845 | 42.193 | 4.991 | 35.455 | 18.538 | 9.984 | 0.984 | 0.168 |
| Tb927.7.1600 | 131.473 | 479.470 | 133.106 | 284.605 | 211.198 | 238.292 | 0.970 | 0.614 |
| Tb927.8.2940 | 27.287 | 72.879 | 36.604 | 30.942 | 30.455 | 50.587 | 0.965 | 0.289 |
| Tb927.8.6000 | 528.373 | 1235.115 | 868.519 | 755.187 | 478.670 | 665.619 | 0.964 | 0.543 |
| Tb927.10.15170 | 37.209 | 149.595 | 116.468 | 58.662 | 71.834 | 99.843 | 0.962 | 0.292 |
| Tb927.10.2930 | 52.093 | 26.850 | 1.664 | 15.149 | 15.227 | 10.983 | 0.962 | 0.126 |
| Tb927.4.5390 | 2.481 | 57.536 | 11.647 | 29.653 | 30.124 | 28.954 | 0.960 | 0.209 |
| Tb927.7.3380 | 89.302 | 65.208 | 44.923 | 11.926 | 45.682 | 43.265 | 0.956 | 0.211 |
| Tb927.11.14360 | 17.364 | 318.368 | 286.179 | 182.431 | 105.930 | 206.009 | 0.950 | 0.185 |
| Tb927.10.9030 | 37.209 | 26.850 | 38.268 | 13.215 | 20.855 | 7.655 | 0.949 | 0.190 |
| Tb927.8.5620 | 2.481 | 130.416 | 1.664 | 75.100 | 80.771 | 47.259 | 0.946 | 0.292 |
| Tb927.10.9410 | 731.784 | 210.967 | 126.451 | 110.555 | 125.461 | 94.185 | 0.939 | 0.255 |
| Tb927.3.2980 | 1857.987 | 1657.049 | 1138.059 | 828.998 | 956.017 | 809.393 | 0.938 | 0.605 |
| Tb927.10.730 | 74.419 | 164.938 | 51.579 | 36.744 | 116.523 | 105.168 | 0.937 | 0.274 |
| Tb927.10.5980 | 37.209 | 176.445 | 1.664 | 95.728 | 99.971 | 81.538 | 0.933 | 0.182 |
| Tb927.10.11840 | 2674.113 | 705.780 | 993.306 | 364.862 | 401.540 | 342.794 | 0.933 | 0.409 |
| Tb927.11.10540 | 173.644 | 268.503 | 151.408 | 94.439 | 138.702 | 189.369 | 0.931 | 0.415 |
| Tb927.9.8610 | 86.822 | 111.237 | 186.349 | 59.951 | 47.668 | 68.559 | 0.922 | 0.326 |
| Tb927.11.3910 | 9466.061 | 26.850 | 121.460 | 29.975 | 11.586 | 0.998 | 0.920 | 0.111 |
| Tb927.11.2030 | 96.744 | 345.219 | 106.485 | 186.621 | 162.867 | 199.020 | 0.917 | 0.544 |
| Tb927.11.9280 | 89.302 | 502.485 | 3.328 | 318.126 | 226.425 | 254.599 | 0.916 | 0.175 |
| Tb927.10.7170 | 24.806 | 141.923 | 104.821 | 75.744 | 50.648 | 99.843 | 0.912 | 0.233 |
| Tb927.8.3970 | 136.434 | 356.726 | 181.357 | 226.911 | 149.295 | 192.697 | 0.912 | 0.479 |
| Tb927.6.1750 | 213.334 | 130.416 | 16.638 | 48.992 | 73.158 | 85.865 | 0.911 | 0.173 |
| Tb927.6.1250 | 17.364 | 30.686 | 36.604 | 4.512 | 27.145 | 17.306 | 0.911 | 0.149 |
| Tb927.10.1750 | 4.961 | 130.416 | 39.932 | 41.257 | 92.689 | 75.215 | 0.904 | 0.190 |
| Tb927.6.1990 | 141.396 | 256.996 | 19.966 | 162.447 | 93.682 | 157.419 | 0.899 | 0.209 |
| Tb927.5.1470 | 672.249 | 1940.895 | 1264.510 | 951.478 | 1184.428 | 1002.755 | 0.892 | 0.494 |
| Tb927.6.2430 | 334.884 | 249.324 | 224.617 | 123.770 | 154.591 | 125.136 | 0.890 | 0.464 |

| | | | | | | | | |
|---|---|---|---|---|---|---|---|---|
| Tb927.3.1880 | 176.124 | 295.354 | 13.311 | 125.381 | 155.253 | 197.356 | 0.890 | 0.181 |
| Tb927.11.10740 | 7.442 | 306.861 | 241.255 | 208.861 | 146.978 | 140.778 | 0.890 | 0.155 |
| Tb927.10.11585 | 64.496 | 46.029 | 8.319 | 14.827 | 14.565 | 45.262 | 0.887 | 0.142 |
| Tb927.10.10520 | 7.442 | 3.836 | 1.664 | 2.579 | 1.324 | 2.330 | 0.884 | 0.071 |
| Tb927.6.1730 | 47.132 | 122.744 | 116.468 | 107.976 | 57.599 | 33.947 | 0.884 | 0.221 |
| Tb927.11.5600 | 126.512 | 280.011 | 179.694 | 84.769 | 144.660 | 225.978 | 0.883 | 0.316 |
| Tb927.7.7070 | 223.256 | 360.562 | 371.034 | 194.357 | 169.157 | 223.315 | 0.882 | 0.452 |
| Tb927.10.4980 | 1284.963 | 1446.082 | 783.663 | 996.602 | 714.033 | 642.988 | 0.882 | 0.480 |
| Tb927.6.2040 | 2495.508 | 210.967 | 1.664 | 215.307 | 40.055 | 88.527 | 0.880 | 0.098 |
| Tb927.5.4380 | 173.644 | 1365.531 | 598.978 | 919.246 | 704.102 | 610.040 | 0.875 | 0.312 |
| Tb927.5.1530 | 148.837 | 226.310 | 133.106 | 99.918 | 127.778 | 143.108 | 0.873 | 0.439 |
| Tb927.3.3020 | 9.922 | 19.179 | 4.991 | 1.934 | 23.503 | 5.991 | 0.873 | 0.100 |
| Tb927.3.1550 | 3859.851 | 4192.487 | 2299.412 | 2006.097 | 2487.696 | 2376.592 | 0.872 | 0.538 |
| Tb927.3.870 | 223.256 | 318.368 | 344.413 | 202.415 | 125.461 | 198.687 | 0.859 | 0.399 |
| Tb927.4.4570 | 52.093 | 130.416 | 76.536 | 51.571 | 95.337 | 69.224 | 0.856 | 0.300 |
| Tb927.1.3200 | 419.225 | 291.518 | 645.566 | 116.356 | 207.556 | 159.749 | 0.855 | 0.396 |
| Tb927.9.2055 | 29.767 | 84.387 | 1.664 | 30.620 | 75.475 | 33.947 | 0.854 | 0.141 |
| Tb927.11.7211 | 27.287 | 38.358 | 58.234 | 21.595 | 14.565 | 27.623 | 0.851 | 0.188 |
| Tb927.8.1260 | 74.419 | 122.744 | 96.502 | 62.852 | 43.034 | 98.512 | 0.849 | 0.276 |
| Tb927.7.2600 | 2.481 | 49.865 | 4.991 | 26.752 | 35.751 | 20.634 | 0.847 | 0.176 |
| Tb927.10.3990 | 37.209 | 61.372 | 3.328 | 50.604 | 37.406 | 14.311 | 0.847 | 0.134 |
| Tb927.11.3460 | 94.264 | 276.175 | 143.089 | 143.108 | 136.716 | 180.716 | 0.847 | 0.407 |
| Tb927.11.790 | 29.767 | 72.879 | 14.974 | 25.785 | 46.344 | 49.589 | 0.845 | 0.211 |
| Tb927.2.3930 | 4.961 | 88.223 | 26.621 | 48.347 | 30.786 | 68.226 | 0.845 | 0.178 |
| Tb927.5.3430 | 285.272 | 425.770 | 91.511 | 274.614 | 219.473 | 217.325 | 0.844 | 0.300 |
| Tb927.10.8040 | 337.365 | 640.572 | 386.008 | 336.176 | 401.540 | 332.809 | 0.844 | 0.566 |
| Tb927.11.10280 | 8324.974 | 8043.591 | 11700.045 | 4686.158 | 4294.793 | 4481.279 | 0.842 | 0.618 |
| Tb927.9.2840 | 2.481 | 7.672 | 1.664 | 2.579 | 5.296 | 4.992 | 0.839 | 0.082 |
| Tb927.8.7800 | 751.629 | 2128.848 | 387.672 | 1402.399 | 1096.374 | 1073.643 | 0.838 | 0.433 |
| Tb927.5.1600 | 171.163 | 145.759 | 68.217 | 80.257 | 66.206 | 98.179 | 0.838 | 0.275 |
| Tb927.1.1080 | 49.612 | 38.358 | 41.596 | 0.967 | 27.145 | 36.276 | 0.838 | 0.110 |
| Tb927.4.3120 | 709.458 | 464.127 | 164.719 | 279.448 | 220.466 | 279.560 | 0.837 | 0.257 |
| Tb927.9.9840 | 2.481 | 76.715 | 1.664 | 20.951 | 84.744 | 23.962 | 0.828 | 0.151 |
| Tb927.11.6440 | 44.651 | 118.909 | 19.966 | 65.430 | 79.447 | 56.578 | 0.824 | 0.260 |
| Tb927.7.1370 | 91.783 | 329.875 | 104.821 | 204.349 | 198.949 | 157.419 | 0.820 | 0.439 |
| Tb927.11.710 | 362.171 | 705.780 | 159.728 | 296.531 | 465.098 | 439.641 | 0.818 | 0.335 |
| Tb927.11.4240 | 203.411 | 456.456 | 36.604 | 286.217 | 232.384 | 261.921 | 0.811 | 0.216 |
| Tb927.4.600 | 109.147 | 410.426 | 11.647 | 292.341 | 221.129 | 190.367 | 0.807 | 0.181 |
| Tb927.5.4190 | 7.442 | 11.507 | 6.655 | 5.479 | 9.269 | 4.992 | 0.806 | 0.102 |
| Tb927.10.16160 | 69.457 | 153.430 | 84.855 | 82.513 | 89.047 | 91.855 | 0.805 | 0.359 |
| Tb927.9.3820 | 3177.679 | 1476.768 | 600.642 | 841.890 | 871.935 | 824.369 | 0.804 | 0.233 |
| Tb927.11.9420 | 220.776 | 207.131 | 188.013 | 89.926 | 149.295 | 116.816 | 0.804 | 0.364 |
| Tb927.8.1240 | 7.442 | 199.460 | 136.434 | 103.464 | 125.792 | 114.154 | 0.801 | 0.150 |
| Tb927.3.3790 | 2143.259 | 199.460 | 1964.982 | 131.505 | 99.640 | 112.490 | 0.800 | 0.500 |
| Tb927.11.8950 | 4.961 | 187.952 | 71.545 | 160.836 | 81.434 | 81.871 | 0.799 | 0.153 |
| Tb927.7.7110 | 64.496 | 141.923 | 109.813 | 100.240 | 92.027 | 52.917 | 0.796 | 0.265 |
| Tb927.11.6290 | 17.364 | 34.522 | 11.647 | 22.884 | 20.524 | 16.308 | 0.794 | 0.164 |
| Tb927.3.4730 | 133.954 | 164.938 | 183.021 | 126.670 | 79.447 | 79.541 | 0.793 | 0.316 |
| Tb927.10.6480 | 27.287 | 291.518 | 262.885 | 182.109 | 125.461 | 198.687 | 0.789 | 0.168 |
| Tb927.4.4330 | 1962.173 | 437.277 | 222.953 | 218.853 | 242.646 | 299.528 | 0.786 | 0.180 |
| Tb927.7.4280 | 2.481 | 15.343 | 1.664 | 4.190 | 17.545 | 4.992 | 0.784 | 0.089 |
| Tb927.10.15390 | 47.132 | 61.372 | 23.294 | 25.463 | 36.413 | 45.262 | 0.781 | 0.191 |
| Tb927.2.4650 | 146.357 | 199.460 | 34.940 | 84.125 | 96.992 | 168.402 | 0.776 | 0.191 |
| Tb927.10.3340 | 208.372 | 360.562 | 86.519 | 236.580 | 186.039 | 211.001 | 0.772 | 0.299 |
| Tb927.8.8110 | 19.845 | 46.029 | 14.974 | 28.364 | 23.172 | 29.620 | 0.767 | 0.181 |
| Tb927.6.1170 | 71.938 | 157.266 | 291.170 | 44.157 | 135.723 | 98.844 | 0.759 | 0.174 |
| Tb927.9.8180 | 44.651 | 199.460 | 410.966 | 125.059 | 89.047 | 140.446 | 0.755 | 0.157 |
| Tb927.5.4180 | 9.922 | 11.507 | 3.328 | 3.223 | 9.600 | 7.655 | 0.754 | 0.088 |
| Tb927.6.850 | 220.776 | 203.295 | 216.298 | 110.555 | 132.743 | 119.479 | 0.749 | 0.392 |
| Tb927.11.11650 | 96.744 | 218.638 | 39.932 | 58.662 | 167.171 | 165.739 | 0.744 | 0.192 |
| Tb927.10.10510 | 4.961 | 3.836 | 3.328 | 3.223 | 2.648 | 0.998 | 0.744 | 0.058 |
| Tb927.3.4460 | 64.496 | 287.682 | 191.340 | 243.671 | 154.922 | 117.815 | 0.741 | 0.215 |
| Tb927.6.2380 | 81.861 | 118.909 | 212.970 | 34.810 | 81.765 | 97.513 | 0.737 | 0.184 |
| Tb927.10.5570 | 52.093 | 153.430 | 33.277 | 83.158 | 112.881 | 81.206 | 0.731 | 0.265 |
| Tb927.4.170 | 91.783 | 53.701 | 6.655 | 37.389 | 33.103 | 26.625 | 0.730 | 0.117 |
| Tb927.9.11970 | 104.186 | 345.219 | 128.115 | 159.869 | 267.804 | 199.353 | 0.724 | 0.324 |
| Tb927.7.1020 | 17.364 | 264.668 | 41.596 | 189.200 | 152.936 | 139.114 | 0.722 | 0.262 |
| Tb927.11.16760 | 756.590 | 809.346 | 221.289 | 477.673 | 468.408 | 526.505 | 0.721 | 0.242 |
| Tb927.3.1410 | 2.481 | 145.759 | 84.855 | 39.000 | 136.385 | 89.859 | 0.721 | 0.109 |
| Tb927.6.3860 | 101.706 | 184.117 | 8.319 | 119.902 | 82.758 | 132.458 | 0.721 | 0.139 |
| Tb927.11.11530 | 156.279 | 99.730 | 219.625 | 24.174 | 84.744 | 73.218 | 0.716 | 0.183 |
| Tb927.11.11770 | 49.612 | 164.938 | 194.668 | 78.323 | 108.909 | 114.819 | 0.712 | 0.185 |
| Tb927.6.3910 | 4.961 | 130.416 | 114.804 | 98.307 | 35.751 | 104.835 | 0.712 | 0.111 |
| Tb927.5.1170 | 24.806 | 130.416 | 143.089 | 100.563 | 65.544 | 74.882 | 0.699 | 0.155 |
| Tb927.11.7216 | 511.009 | 57.536 | 99.830 | 27.719 | 47.668 | 30.951 | 0.699 | 0.155 |
| Tb927.11.15980 | 434.109 | 840.032 | 291.170 | 577.591 | 450.864 | 524.175 | 0.699 | 0.381 |
| Tb927.11.12820 | 19.845 | 53.701 | 28.285 | 45.124 | 30.124 | 24.295 | 0.694 | 0.161 |
| Tb927.10.13335 | 2.481 | 53.701 | 1.664 | 51.893 | 29.131 | 18.970 | 0.688 | 0.128 |
| Tb927.11.1340 | 230.698 | 487.142 | 1154.697 | 257.208 | 313.486 | 336.803 | 0.687 | 0.183 |
| Tb927.10.11560 | 24.806 | 126.580 | 96.502 | 83.802 | 69.847 | 82.204 | 0.687 | 0.173 |
| Tb927.9.3840 | 32.248 | 172.609 | 434.259 | 87.025 | 98.316 | 136.452 | 0.686 | 0.128 |

| | | | | | | | | |
|---|---|---|---|---|---|---|---|---|
| Tb927.3.4380 | 607.753 | 671.258 | 620.608 | 344.879 | 528.987 | 378.404 | 0.685 | 0.370 |
| Tb927.10.12880 | 7.442 | 99.730 | 8.319 | 70.587 | 60.910 | 55.912 | 0.675 | 0.197 |
| Tb927.10.5650 | 17.364 | 92.058 | 106.485 | 67.042 | 36.413 | 69.557 | 0.675 | 0.135 |
| Tb927.10.1150 | 161.241 | 337.547 | 76.536 | 275.903 | 191.336 | 167.736 | 0.673 | 0.241 |
| Tb927.11.2050 | 218.295 | 172.609 | 151.408 | 122.480 | 122.812 | 80.207 | 0.670 | 0.261 |
| Tb927.11.715 | 32.248 | 42.193 | 54.906 | 9.992 | 28.469 | 41.268 | 0.667 | 0.125 |
| Tb927.10.15490 | 496.125 | 333.711 | 322.783 | 258.820 | 187.363 | 185.042 | 0.665 | 0.302 |
| Tb927.10.15960 | 7.442 | 84.387 | 66.553 | 43.835 | 58.592 | 57.576 | 0.662 | 0.124 |
| Tb927.9.1670 | 322.481 | 226.310 | 148.081 | 99.918 | 147.309 | 184.709 | 0.652 | 0.211 |
| Tb927.3.4920 | 74.419 | 149.595 | 8.319 | 87.670 | 82.427 | 115.485 | 0.652 | 0.130 |
| Tb927.8.6120 | 111.628 | 387.412 | 379.353 | 186.944 | 291.307 | 261.921 | 0.651 | 0.190 |
| Tb927.9.13225 | 19.845 | 46.029 | 3.328 | 34.810 | 21.517 | 31.617 | 0.651 | 0.112 |
| Tb927.1.1650 | 354.729 | 19.179 | 104.821 | 15.471 | 15.227 | 5.991 | 0.649 | 0.123 |
| Tb927.10.5590 | 57.054 | 241.653 | 4.991 | 172.117 | 120.164 | 170.731 | 0.647 | 0.131 |
| Tb927.2.1860 | 2006.825 | 2934.357 | 1297.787 | 1818.187 | 1875.951 | 1930.960 | 0.646 | 0.377 |
| Tb927.5.1560 | 2.481 | 72.879 | 48.251 | 64.786 | 44.358 | 30.618 | 0.646 | 0.099 |
| Tb927.6.630 | 71.938 | 184.117 | 156.400 | 122.480 | 124.137 | 106.499 | 0.645 | 0.221 |
| Tb927.11.13850 | 81.861 | 53.701 | 26.621 | 14.827 | 62.896 | 25.294 | 0.645 | 0.114 |
| Tb927.7.5300 | 52.093 | 126.580 | 134.770 | 75.422 | 76.468 | 91.190 | 0.644 | 0.187 |
| Tb927.2.4850 | 218.295 | 395.083 | 329.438 | 199.192 | 242.314 | 317.833 | 0.642 | 0.278 |
| Tb927.11.6590 | 111.628 | 122.744 | 104.821 | 75.100 | 71.834 | 89.859 | 0.637 | 0.252 |
| Tb927.2.170 | 19.845 | 15.343 | 13.311 | 0.645 | 22.841 | 6.323 | 0.627 | 0.063 |
| Tb927.8.5000 | 19.845 | 88.223 | 36.604 | 60.918 | 63.227 | 47.259 | 0.627 | 0.174 |
| Tb927.3.1390 | 32.248 | 88.223 | 158.064 | 49.314 | 86.399 | 36.276 | 0.622 | 0.126 |
| Tb927.10.1900 | 186.047 | 617.558 | 26.621 | 399.350 | 344.272 | 460.941 | 0.621 | 0.148 |
| Tb927.3.4520 | 592.869 | 905.240 | 359.387 | 590.484 | 630.614 | 552.464 | 0.615 | 0.310 |
| Tb927.3.1210 | 478.760 | 233.981 | 146.417 | 144.398 | 160.550 | 154.424 | 0.612 | 0.181 |
| Tb927.3.5120 | 310.078 | 303.025 | 176.366 | 247.217 | 155.584 | 193.029 | 0.609 | 0.233 |
| Tb927.10.3900 | 320.000 | 368.233 | 63.225 | 211.762 | 246.949 | 266.248 | 0.608 | 0.155 |
| Tb927.6.1120 | 277.830 | 349.054 | 364.379 | 214.663 | 247.942 | 224.646 | 0.608 | 0.311 |
| Tb927.10.4210 | 32.248 | 138.087 | 66.553 | 113.778 | 93.351 | 64.898 | 0.607 | 0.174 |
| Tb927.10.9770 | 44.651 | 84.387 | 1.664 | 60.273 | 61.903 | 44.929 | 0.599 | 0.091 |
| Tb927.8.6770 | 347.287 | 333.711 | 184.685 | 231.423 | 250.590 | 179.051 | 0.599 | 0.233 |
| Tb927.11.16390 | 625.117 | 429.605 | 570.693 | 341.333 | 259.859 | 252.270 | 0.595 | 0.312 |
| Tb927.7.7520 | 44.651 | 264.668 | 76.536 | 101.530 | 198.287 | 226.643 | 0.593 | 0.181 |
| Tb927.9.2490 | 44.651 | 95.894 | 63.225 | 34.488 | 79.116 | 77.212 | 0.592 | 0.155 |
| Tb927.3.4150 | 682.172 | 1024.148 | 1063.187 | 754.865 | 644.848 | 641.989 | 0.590 | 0.306 |
| Tb927.7.2710 | 560.621 | 1599.512 | 678.842 | 962.437 | 1155.628 | 1072.978 | 0.589 | 0.361 |
| Tb927.11.2720 | 27.287 | 218.638 | 109.813 | 178.563 | 147.640 | 110.160 | 0.588 | 0.151 |
| Tb927.11.16030 | 178.605 | 437.277 | 224.617 | 217.241 | 336.327 | 319.830 | 0.587 | 0.262 |
| Tb927.3.4770 | 148.837 | 161.102 | 206.315 | 139.563 | 102.951 | 79.874 | 0.584 | 0.204 |
| Tb927.9.6470 | 186.047 | 157.266 | 8.319 | 110.877 | 114.206 | 89.859 | 0.583 | 0.093 |
| Tb927.2.1250 | 218.295 | 207.131 | 222.953 | 127.637 | 139.033 | 148.433 | 0.582 | 0.277 |
| Tb927.3.5400 | 240.621 | 303.025 | 69.881 | 216.274 | 236.025 | 156.420 | 0.579 | 0.160 |
| Tb927.5.1480 | 22.326 | 134.252 | 31.613 | 127.637 | 51.972 | 90.191 | 0.578 | 0.155 |
| Tb927.8.2000 | 401.861 | 260.832 | 256.230 | 174.373 | 172.798 | 177.387 | 0.577 | 0.259 |
| Tb927.4.3350 | 24.806 | 233.981 | 104.821 | 207.572 | 122.150 | 141.111 | 0.576 | 0.145 |
| Tb927.11.14230 | 32.248 | 306.861 | 171.374 | 193.390 | 185.708 | 238.624 | 0.576 | 0.142 |
| Tb927.10.7240 | 133.954 | 625.229 | 123.123 | 433.193 | 401.209 | 424.998 | 0.575 | 0.325 |
| Tb927.11.16950 | 114.109 | 172.609 | 101.494 | 141.819 | 112.881 | 93.187 | 0.574 | 0.216 |
| Tb927.8.8020 | 49.612 | 57.536 | 24.957 | 40.934 | 38.069 | 37.275 | 0.570 | 0.142 |
| Tb927.10.640 | 166.202 | 322.204 | 101.494 | 288.151 | 181.074 | 182.047 | 0.570 | 0.207 |
| Tb927.9.9200 | 19.845 | 191.788 | 121.460 | 127.960 | 125.130 | 134.788 | 0.569 | 0.128 |
| Tb927.6.3660 | 173.644 | 88.223 | 36.604 | 68.009 | 61.903 | 48.590 | 0.568 | 0.123 |
| Tb927.11.14380 | 22.326 | 130.416 | 322.783 | 74.133 | 71.834 | 118.147 | 0.567 | 0.096 |
| Tb927.1.3010 | 76.899 | 253.160 | 89.847 | 171.795 | 202.591 | 138.449 | 0.567 | 0.232 |
| Tb927.11.16230 | 290.233 | 398.919 | 462.544 | 221.754 | 290.976 | 297.199 | 0.563 | 0.245 |
| Tb927.11.8290 | 161.241 | 471.799 | 196.332 | 294.597 | 260.521 | 405.029 | 0.560 | 0.250 |
| Tb927.4.770 | 2230.081 | 2343.650 | 459.217 | 1786.922 | 1416.480 | 1571.859 | 0.558 | 0.151 |
| Tb927.11.14460 | 9.922 | 291.518 | 8.319 | 250.440 | 152.605 | 191.033 | 0.558 | 0.196 |
| Tb927.10.9810 | 855.815 | 889.897 | 434.259 | 801.923 | 499.525 | 514.856 | 0.556 | 0.206 |
| Tb927.11.1690 | 1736.437 | 4994.161 | 3337.641 | 3673.762 | 3419.216 | 3104.114 | 0.555 | 0.255 |
| Tb927.11.10060 | 143.876 | 214.803 | 6.655 | 146.976 | 139.033 | 152.760 | 0.554 | 0.092 |
| Tb927.4.1710 | 52.093 | 61.372 | 38.268 | 41.901 | 50.979 | 32.615 | 0.553 | 0.146 |
| Tb927.11.3300 | 62.016 | 299.189 | 204.651 | 172.762 | 167.833 | 272.571 | 0.550 | 0.152 |
| Tb927.10.13780 | 158.760 | 191.788 | 113.140 | 147.621 | 151.612 | 94.518 | 0.547 | 0.192 |
| Tb927.11.5380 | 66.977 | 115.073 | 121.460 | 88.959 | 62.234 | 85.199 | 0.546 | 0.166 |
| Tb927.11.6770 | 166.202 | 372.069 | 131.442 | 170.828 | 323.086 | 270.907 | 0.545 | 0.203 |
| Tb927.9.13330 | 86.822 | 111.237 | 19.966 | 123.125 | 48.330 | 57.243 | 0.545 | 0.109 |
| Tb927.5.2440 | 1679.382 | 2032.953 | 1184.646 | 1311.505 | 1423.101 | 1446.057 | 0.545 | 0.308 |
| Tb927.8.7230 | 4.961 | 30.686 | 43.260 | 20.306 | 20.193 | 22.631 | 0.544 | 0.082 |
| Tb927.7.6855 | 71.938 | 69.044 | 91.511 | 77.356 | 40.055 | 24.628 | 0.544 | 0.124 |
| Tb927.10.1680 | 4.961 | 72.879 | 131.442 | 42.546 | 47.668 | 60.239 | 0.539 | 0.079 |
| Tb927.10.3860 | 121.551 | 84.387 | 89.847 | 56.083 | 60.248 | 58.574 | 0.533 | 0.175 |
| Tb927.10.6450 | 106.667 | 207.131 | 104.821 | 88.637 | 185.708 | 156.420 | 0.529 | 0.172 |
| Tb927.11.18680 | 42.171 | 42.193 | 43.260 | 10.314 | 32.772 | 44.929 | 0.524 | 0.094 |
| Tb927.5.2830 | 2.481 | 23.015 | 59.898 | 13.537 | 20.855 | 13.645 | 0.523 | 0.063 |
| Tb927.11.12040 | 2.481 | 61.372 | 3.328 | 56.405 | 37.406 | 34.279 | 0.523 | 0.111 |
| Tb927.11.7270 | 22.326 | 141.923 | 78.200 | 78.968 | 114.537 | 103.171 | 0.521 | 0.130 |
| Tb927.8.1270 | 235.659 | 88.223 | 49.915 | 57.372 | 67.530 | 59.573 | 0.521 | 0.113 |
| Tb927.9.12850 | 290.233 | 444.948 | 94.838 | 293.308 | 277.073 | 361.098 | 0.519 | 0.155 |

| | | | | | | | | |
|---|---|---|---|---|---|---|---|---|
| Tb927.3.5440 | 12.403 | 99.730 | 214.634 | 82.513 | 62.896 | 63.567 | 0.518 | 0.084 |
| Tb927.7.1400 | 32.248 | 157.266 | 3.328 | 82.835 | 135.392 | 112.822 | 0.511 | 0.100 |
| Tb927.10.5250 | 66.977 | 126.580 | 84.855 | 98.307 | 91.364 | 76.879 | 0.511 | 0.175 |
| Tb927.7.4370 | 84.341 | 141.923 | 124.787 | 58.017 | 118.509 | 123.139 | 0.507 | 0.147 |
| Tb927.11.9350 | 153.799 | 199.460 | 109.813 | 139.241 | 163.529 | 118.813 | 0.505 | 0.190 |
| Tb927.11.13310 | 198.450 | 99.730 | 1.664 | 41.257 | 98.978 | 71.554 | 0.498 | 0.060 |
| Tb927.4.920 | 12.403 | 130.416 | 63.225 | 96.695 | 95.337 | 85.532 | 0.495 | 0.110 |
| Tb927.7.2320 | 208.372 | 329.875 | 76.536 | 161.481 | 265.156 | 276.897 | 0.492 | 0.142 |
| Tb927.5.1090 | 176.124 | 237.817 | 141.425 | 165.671 | 190.343 | 151.428 | 0.492 | 0.204 |
| Tb927.8.8070 | 312.559 | 456.456 | 444.242 | 429.648 | 204.908 | 339.466 | 0.491 | 0.173 |
| Tb927.4.4230 | 156.279 | 241.653 | 99.830 | 171.795 | 172.798 | 171.730 | 0.490 | 0.191 |
| Tb927.11.13520 | 111.628 | 99.730 | 16.638 | 83.158 | 73.820 | 56.578 | 0.486 | 0.092 |
| Tb927.5.660 | 491.164 | 847.703 | 763.697 | 613.368 | 586.255 | 617.362 | 0.485 | 0.232 |
| Tb927.10.9120 | 76.899 | 187.952 | 183.021 | 138.596 | 121.157 | 144.439 | 0.480 | 0.149 |
| Tb927.7.3060 | 151.318 | 379.740 | 109.813 | 264.299 | 276.411 | 276.232 | 0.480 | 0.214 |
| Tb927.10.5040 | 166.202 | 134.252 | 178.030 | 87.025 | 88.385 | 113.821 | 0.478 | 0.178 |
| Tb927.10.8590 | 2.481 | 88.223 | 3.328 | 49.959 | 89.378 | 51.253 | 0.474 | 0.108 |
| Tb927.10.1830 | 86.822 | 187.952 | 89.847 | 189.522 | 59.254 | 157.419 | 0.473 | 0.122 |
| Tb927.4.4480 | 133.954 | 149.595 | 976.668 | 178.886 | 85.075 | 60.904 | 0.466 | 0.088 |
| Tb927.6.4010 | 84.341 | 226.310 | 362.715 | 133.761 | 160.219 | 197.689 | 0.466 | 0.112 |
| Tb927.3.5520 | 47.132 | 625.229 | 647.229 | 596.285 | 345.596 | 417.010 | 0.465 | 0.085 |
| Tb927.11.10220 | 4.961 | 61.372 | 53.243 | 46.414 | 29.131 | 57.909 | 0.464 | 0.073 |
| Tb927.5.760 | 34.729 | 53.701 | 14.974 | 19.339 | 27.476 | 70.223 | 0.461 | 0.080 |
| Tb927.9.3760 | 342.326 | 345.219 | 153.072 | 194.357 | 276.080 | 284.219 | 0.457 | 0.150 |
| Tb927.6.4340 | 32.248 | 57.536 | 96.502 | 48.025 | 29.131 | 48.923 | 0.453 | 0.094 |
| Tb927.7.4460 | 225.737 | 471.799 | 469.200 | 390.970 | 355.527 | 288.879 | 0.451 | 0.159 |
| Tb927.8.4390 | 111.628 | 398.919 | 232.936 | 388.069 | 219.142 | 271.572 | 0.446 | 0.142 |
| Tb927.6.2420 | 188.527 | 314.532 | 227.945 | 300.721 | 154.260 | 238.292 | 0.445 | 0.155 |
| Tb927.10.8870 | 119.070 | 341.383 | 86.519 | 259.142 | 259.197 | 235.962 | 0.441 | 0.186 |
| Tb927.11.9170 | 315.039 | 690.437 | 276.196 | 478.962 | 540.904 | 509.531 | 0.438 | 0.224 |
| Tb927.1.2770 | 4.961 | 61.372 | 1.664 | 14.504 | 77.130 | 44.929 | 0.431 | 0.066 |
| Tb927.11.16550 | 151.318 | 429.605 | 241.255 | 335.209 | 284.686 | 336.803 | 0.430 | 0.174 |
| Tb927.5.550 | 347.287 | 556.185 | 382.681 | 298.143 | 438.947 | 502.875 | 0.428 | 0.174 |
| Tb927.1.1010 | 12.403 | 107.401 | 111.477 | 70.265 | 76.137 | 93.187 | 0.427 | 0.077 |
| Tb927.5.4360 | 42.171 | 149.595 | 74.872 | 147.299 | 125.461 | 61.570 | 0.425 | 0.108 |
| Tb927.7.3740 | 151.318 | 291.518 | 181.357 | 209.183 | 219.804 | 222.982 | 0.424 | 0.185 |
| Tb927.11.7700 | 114.109 | 237.817 | 29.949 | 147.299 | 182.398 | 202.681 | 0.422 | 0.105 |
| Tb927.11.13560 | 300.155 | 187.952 | 4.991 | 157.935 | 112.219 | 150.763 | 0.422 | 0.056 |
| Tb927.7.6690 | 2.481 | 53.701 | 139.762 | 51.248 | 35.420 | 33.614 | 0.422 | 0.051 |
| Tb927.10.9380 | 181.086 | 260.832 | 111.477 | 186.299 | 217.818 | 181.714 | 0.418 | 0.155 |
| Tb927.9.9550 | 99.225 | 441.113 | 369.370 | 313.936 | 345.265 | 332.477 | 0.416 | 0.111 |
| Tb927.5.293b | 183.566 | 210.967 | 1.664 | 170.183 | 128.771 | 175.391 | 0.416 | 0.052 |
| Tb927.4.4040 | 106.667 | 218.638 | 81.528 | 188.233 | 129.102 | 175.058 | 0.414 | 0.149 |
| Tb927.11.15820 | 141.396 | 134.252 | 118.132 | 64.141 | 119.171 | 119.146 | 0.413 | 0.124 |
| Tb927.4.5070 | 138.915 | 264.668 | 18.302 | 242.382 | 163.529 | 190.367 | 0.413 | 0.084 |
| Tb927.8.4760 | 295.194 | 295.354 | 374.361 | 189.200 | 234.370 | 243.284 | 0.410 | 0.172 |
| Tb927.10.4740 | 42.171 | 103.566 | 73.208 | 55.116 | 92.358 | 86.530 | 0.409 | 0.109 |
| Tb927.11.6490 | 2.481 | 176.445 | 76.536 | 139.241 | 141.350 | 118.480 | 0.408 | 0.063 |
| Tb927.10.5990 | 697.055 | 145.759 | 314.464 | 84.447 | 116.854 | 128.464 | 0.407 | 0.123 |
| Tb927.10.3150 | 94.264 | 226.310 | 201.323 | 205.316 | 183.060 | 124.138 | 0.406 | 0.121 |
| Tb927.9.10000 | 37.209 | 153.430 | 109.813 | 107.976 | 124.468 | 116.816 | 0.398 | 0.104 |
| Tb927.8.860 | 191.008 | 452.620 | 286.179 | 334.242 | 439.609 | 258.593 | 0.395 | 0.145 |
| Tb927.3.1220 | 285.272 | 441.113 | 517.451 | 289.762 | 390.285 | 326.819 | 0.394 | 0.147 |
| Tb927.9.4360 | 131.473 | 76.715 | 58.234 | 45.124 | 82.427 | 47.925 | 0.391 | 0.091 |
| Tb927.9.1920 | 2.481 | 49.865 | 8.319 | 83.802 | 29.131 | 1.331 | 0.389 | 0.040 |
| Tb927.3.2860 | 235.659 | 264.668 | 242.919 | 182.753 | 217.156 | 207.007 | 0.388 | 0.166 |
| Tb927.11.9590 | 337.365 | 95.894 | 68.217 | 54.471 | 99.640 | 65.896 | 0.387 | 0.078 |
| Tb927.10.8020 | 156.279 | 222.474 | 76.536 | 135.695 | 235.694 | 139.780 | 0.385 | 0.109 |
| Tb927.5.3310 | 563.102 | 590.707 | 176.366 | 319.093 | 532.959 | 507.867 | 0.382 | 0.102 |
| Tb927.9.4960 | 14.884 | 38.358 | 1.664 | 28.686 | 50.317 | 9.319 | 0.382 | 0.047 |
| Tb927.1.760 | 158.760 | 356.726 | 227.945 | 435.449 | 198.287 | 187.705 | 0.382 | 0.109 |
| Tb927.6.4940 | 29.767 | 157.266 | 109.813 | 115.067 | 148.302 | 98.844 | 0.381 | 0.089 |
| Tb927.11.10440 | 148.837 | 107.401 | 84.855 | 50.604 | 81.765 | 115.152 | 0.381 | 0.094 |
| Tb927.11.3930 | 62.016 | 84.387 | 93.174 | 78.968 | 70.510 | 45.262 | 0.378 | 0.099 |
| Tb927.7.3270 | 138.915 | 80.551 | 11.647 | 66.397 | 46.675 | 72.885 | 0.378 | 0.058 |
| Tb927.3.730 | 1473.491 | 1169.907 | 1341.046 | 863.163 | 814.005 | 1024.055 | 0.378 | 0.190 |
| Tb927.9.3620 | 1317.211 | 287.682 | 169.711 | 214.018 | 236.025 | 215.993 | 0.374 | 0.075 |
| Tb927.10.16100 | 94.264 | 241.653 | 351.068 | 212.407 | 158.895 | 189.369 | 0.371 | 0.092 |
| Tb927.10.800 | 503.567 | 724.959 | 369.370 | 608.211 | 460.464 | 615.032 | 0.369 | 0.157 |
| Tb927.5.4280 | 81.861 | 276.175 | 21.630 | 284.283 | 179.419 | 179.051 | 0.366 | 0.089 |
| Tb927.7.1410 | 178.605 | 92.058 | 78.200 | 108.621 | 49.986 | 55.912 | 0.364 | 0.084 |
| Tb927.9.7760 | 54.574 | 76.715 | 24.957 | 58.662 | 61.241 | 58.907 | 0.364 | 0.089 |
| Tb927.9.10140 | 419.225 | 245.489 | 366.042 | 210.150 | 177.763 | 185.042 | 0.362 | 0.155 |
| Tb927.4.5150 | 37.209 | 7.672 | 23.294 | 0.322 | 7.283 | 10.317 | 0.361 | 0.033 |
| Tb927.9.2891 | 59.535 | 61.372 | 64.889 | 34.488 | 54.289 | 54.581 | 0.361 | 0.091 |
| Tb927.11.11040 | 133.954 | 138.087 | 63.225 | 120.224 | 81.765 | 121.475 | 0.357 | 0.096 |
| Tb927.2.5250 | 128.992 | 42.193 | 9.983 | 21.595 | 41.048 | 36.276 | 0.356 | 0.049 |
| Tb927.8.2470 | 24.806 | 122.744 | 53.243 | 113.778 | 99.309 | 74.882 | 0.355 | 0.092 |
| Tb927.8.7440 | 96.744 | 134.252 | 4.991 | 146.009 | 77.792 | 91.190 | 0.355 | 0.052 |
| Tb927.10.10390 | 96.744 | 425.770 | 244.583 | 411.920 | 297.928 | 289.544 | 0.354 | 0.105 |
| Tb927.4.2080 | 14.884 | 65.208 | 3.328 | 84.447 | 44.027 | 24.628 | 0.353 | 0.057 |

| | | | | | | | | |
|---|---|---|---|---|---|---|---|---|
| Tb927.9.2140 | 54.574 | 203.295 | 9.983 | 214.340 | 102.288 | 160.747 | 0.353 | 0.072 |
| Tb927.8.1290 | 9.922 | 26.850 | 11.647 | 19.017 | 23.834 | 20.301 | 0.351 | 0.058 |
| Tb927.9.10890 | 699.536 | 878.389 | 638.910 | 742.617 | 629.289 | 695.239 | 0.350 | 0.174 |
| Tb927.10.6400 | 240.621 | 180.281 | 201.323 | 189.200 | 114.206 | 121.808 | 0.347 | 0.114 |
| Tb927.8.4980 | 27.287 | 69.044 | 48.251 | 59.306 | 53.296 | 50.254 | 0.347 | 0.086 |
| Tb927.11.9000 | 2.481 | 11.507 | 36.604 | 13.215 | 6.952 | 6.989 | 0.346 | 0.035 |
| Tb927.7.2120 | 203.411 | 372.069 | 475.855 | 315.870 | 295.610 | 267.912 | 0.344 | 0.109 |
| Tb927.11.20240 | 119.070 | 65.208 | 329.438 | 122.803 | 11.917 | 19.636 | 0.342 | 0.048 |
| Tb927.11.14080 | 27398.491 | 360.562 | 121.460 | 257.531 | 297.928 | 300.194 | 0.338 | 0.040 |
| Tb927.6.670 | 39.690 | 130.416 | 1.664 | 144.720 | 56.937 | 107.830 | 0.338 | 0.049 |
| Tb927.8.4150 | 176.124 | 187.952 | 39.932 | 148.266 | 170.150 | 127.799 | 0.338 | 0.075 |
| Tb927.9.10820 | 22.326 | 126.580 | 36.604 | 106.364 | 95.999 | 98.512 | 0.336 | 0.097 |
| Tb927.9.3370 | 200.931 | 264.668 | 178.030 | 210.795 | 217.156 | 201.683 | 0.335 | 0.141 |
| Tb927.11.15470 | 267.907 | 487.142 | 387.672 | 387.747 | 368.768 | 404.696 | 0.332 | 0.141 |
| Tb927.9.10670 | 81.861 | 268.503 | 231.272 | 148.910 | 252.245 | 242.285 | 0.324 | 0.084 |
| Tb927.8.2395 | 158.760 | 161.102 | 1.664 | 133.761 | 137.047 | 116.150 | 0.321 | 0.040 |
| Tb927.7.2790 | 339.845 | 410.426 | 331.102 | 279.126 | 356.189 | 352.112 | 0.318 | 0.138 |
| Tb927.11.6740 | 1014.575 | 352.890 | 420.949 | 209.183 | 287.666 | 353.111 | 0.317 | 0.092 |
| Tb927.6.4140 | 99.225 | 38.358 | 8.319 | 26.430 | 27.807 | 38.273 | 0.315 | 0.043 |
| Tb927.9.15070 | 14.884 | 418.098 | 46.587 | 390.970 | 294.286 | 323.158 | 0.315 | 0.091 |
| Tb927.10.5820 | 49.612 | 141.923 | 39.932 | 169.861 | 84.413 | 88.195 | 0.314 | 0.082 |
| Tb927.7.280 | 7.442 | 38.358 | 74.872 | 36.099 | 37.738 | 18.970 | 0.310 | 0.042 |
| Tb927.8.2170 | 195.969 | 65.208 | 4.991 | 50.926 | 48.993 | 57.909 | 0.310 | 0.039 |
| Tb927.4.4200 | 2949.462 | 1657.049 | 1925.050 | 1407.556 | 1276.454 | 1330.905 | 0.308 | 0.137 |
| Tb927.10.11530 | 667.288 | 747.973 | 963.357 | 632.707 | 596.848 | 582.749 | 0.308 | 0.136 |
| Tb927.4.1100 | 47.132 | 11.507 | 104.821 | 21.273 | 1.324 | 5.325 | 0.305 | 0.033 |
| Tb927.11.1800 | 12.403 | 19.179 | 23.294 | 12.893 | 17.876 | 15.975 | 0.300 | 0.045 |
| Tb927.7.1840 | 153.799 | 218.638 | 76.536 | 177.919 | 169.488 | 186.373 | 0.297 | 0.092 |
| Tb927.7.7530 | 59.535 | 218.638 | 81.528 | 113.455 | 191.998 | 228.640 | 0.296 | 0.086 |
| Tb927.7.6350 | 39.690 | 99.730 | 123.123 | 86.703 | 98.978 | 59.240 | 0.289 | 0.062 |
| Tb927.7.1760 | 69.457 | 226.310 | 74.872 | 156.001 | 233.708 | 167.070 | 0.286 | 0.094 |
| Tb927.11.3550 | 141.396 | 594.543 | 63.225 | 572.112 | 403.526 | 488.564 | 0.285 | 0.090 |
| Tb927.11.7950 | 49.612 | 130.416 | 59.898 | 77.034 | 136.385 | 108.829 | 0.280 | 0.078 |
| Tb927.11.15750 | 4480.007 | 6121.875 | 4823.440 | 5320.799 | 4751.615 | 5063.363 | 0.279 | 0.149 |
| Tb927.10.14615 | 143.876 | 138.087 | 59.898 | 114.422 | 121.488 | 106.832 | 0.273 | 0.071 |
| Tb927.7.7497 | 461.396 | 76.715 | 196.332 | 32.232 | 98.647 | 59.573 | 0.273 | 0.057 |
| Tb927.7.3690 | 151.318 | 157.266 | 1.664 | 132.150 | 103.613 | 154.756 | 0.273 | 0.033 |
| Tb927.2.4870 | 79.380 | 260.832 | 194.668 | 205.638 | 199.280 | 243.284 | 0.272 | 0.077 |
| Tb927.11.10130 | 27.287 | 360.562 | 19.966 | 289.440 | 232.715 | 375.409 | 0.269 | 0.089 |
| Tb927.8.4790 | 71.938 | 122.744 | 196.332 | 101.207 | 110.895 | 93.519 | 0.269 | 0.066 |
| Tb927.11.6280 | 183.566 | 283.846 | 151.408 | 221.754 | 222.122 | 263.585 | 0.267 | 0.102 |
| Tb927.7.2770 | 250.543 | 291.518 | 106.485 | 141.819 | 313.486 | 271.905 | 0.266 | 0.066 |
| Tb927.7.7220 | 84.341 | 141.923 | 28.285 | 153.423 | 120.826 | 80.207 | 0.264 | 0.058 |
| Tb927.8.7820 | 2058.918 | 2520.095 | 1159.689 | 1875.559 | 2208.306 | 2212.850 | 0.264 | 0.100 |
| Tb927.10.480 | 76.899 | 7.672 | 6.655 | 2.901 | 4.303 | 11.981 | 0.263 | 0.024 |
| Tb927.10.7280 | 99.225 | 38.358 | 1.664 | 29.331 | 50.979 | 15.642 | 0.262 | 0.027 |
| Tb927.5.3090 | 79.380 | 406.591 | 525.770 | 374.532 | 365.127 | 278.561 | 0.261 | 0.051 |
| Tb927.6.1070 | 1669.460 | 1541.976 | 1254.527 | 1243.819 | 1393.639 | 1225.072 | 0.260 | 0.119 |
| Tb927.3.5600 | 181.086 | 92.058 | 201.323 | 58.017 | 74.813 | 97.846 | 0.260 | 0.075 |
| Tb927.11.12780 | 24.806 | 38.358 | 28.285 | 42.546 | 27.145 | 26.625 | 0.257 | 0.048 |
| Tb927.11.9010 | 2.481 | 11.507 | 18.302 | 16.760 | 6.621 | 5.658 | 0.249 | 0.024 |
| Tb927.9.7000 | 275.349 | 260.832 | 933.408 | 342.945 | 184.384 | 133.124 | 0.245 | 0.052 |
| Tb927.10.10790 | 57.054 | 7.672 | 4.991 | 3.545 | 15.227 | 0.666 | 0.244 | 0.019 |
| Tb927.11.1710 | 153.799 | 168.773 | 116.468 | 176.629 | 117.847 | 134.122 | 0.240 | 0.075 |
| Tb927.10.14170 | 198.450 | 299.189 | 113.140 | 282.994 | 203.915 | 274.568 | 0.237 | 0.075 |
| Tb927.5.910 | 42.171 | 49.865 | 28.285 | 29.008 | 53.627 | 44.596 | 0.234 | 0.047 |
| Tb927.5.4150 | 89.302 | 187.952 | 33.277 | 207.894 | 128.440 | 145.105 | 0.228 | 0.054 |
| Tb927.11.20730 | 17.364 | 138.087 | 148.081 | 99.918 | 119.502 | 134.788 | 0.226 | 0.039 |
| Tb927.11.13640 | 362.171 | 260.832 | 158.064 | 288.151 | 197.294 | 183.711 | 0.226 | 0.060 |
| Tb927.8.4850 | 163.721 | 337.547 | 269.540 | 319.416 | 276.080 | 271.240 | 0.224 | 0.077 |
| Tb927.9.7550 | 379.535 | 314.532 | 307.808 | 327.473 | 239.997 | 243.284 | 0.219 | 0.080 |
| Tb927.10.12450 | 248.062 | 122.744 | 154.736 | 115.067 | 75.806 | 125.802 | 0.218 | 0.059 |
| Tb927.3.3300 | 151.318 | 176.445 | 64.889 | 165.993 | 156.247 | 134.788 | 0.212 | 0.055 |
| Tb927.3.2250 | 513.489 | 590.707 | 216.298 | 496.367 | 528.325 | 506.536 | 0.211 | 0.063 |
| Tb927.1.1000 | 79.380 | 38.358 | 4.991 | 44.157 | 37.738 | 17.639 | 0.209 | 0.025 |
| Tb927.4.3470 | 91.783 | 187.952 | 18.302 | 192.745 | 149.626 | 145.438 | 0.209 | 0.041 |
| Tb927.10.13150 | 6370.242 | 406.591 | 4259.402 | 436.739 | 278.066 | 341.462 | 0.208 | 0.074 |
| Tb927.11.13580 | 24.806 | 30.686 | 1.664 | 1.612 | 41.710 | 36.609 | 0.204 | 0.018 |
| Tb927.8.7970 | 317.520 | 168.773 | 397.655 | 147.943 | 158.895 | 134.122 | 0.199 | 0.070 |
| Tb927.10.13000 | 694.575 | 744.138 | 735.412 | 756.154 | 607.441 | 581.751 | 0.199 | 0.084 |
| Tb927.2.6320 | 42.171 | 107.401 | 33.277 | 114.745 | 79.116 | 87.196 | 0.197 | 0.051 |
| Tb927.8.3550 | 1339.537 | 414.262 | 683.834 | 300.077 | 368.106 | 418.009 | 0.194 | 0.060 |
| Tb927.11.4670 | 128.992 | 88.223 | 19.966 | 73.166 | 85.406 | 72.885 | 0.193 | 0.033 |
| Tb927.11.6830 | 39.690 | 61.372 | 4.991 | 82.191 | 23.503 | 55.579 | 0.191 | 0.026 |
| Tb927.9.13580 | 1349.459 | 283.846 | 437.587 | 230.134 | 233.377 | 283.554 | 0.189 | 0.047 |
| Tb927.11.4550 | 74.419 | 115.073 | 118.132 | 136.018 | 53.296 | 113.821 | 0.188 | 0.041 |
| Tb927.7.4270 | 158.760 | 145.759 | 103.157 | 149.232 | 82.427 | 152.427 | 0.187 | 0.048 |
| Tb927.3.630 | 630.078 | 441.113 | 118.132 | 336.176 | 442.588 | 390.718 | 0.178 | 0.036 |
| Tb927.4.4550 | 114.109 | 214.803 | 39.932 | 165.026 | 228.080 | 177.055 | 0.177 | 0.042 |
| Tb927.10.5510 | 54.574 | 333.711 | 357.723 | 297.820 | 292.631 | 296.200 | 0.175 | 0.033 |
| Tb927.7.540 | 235.659 | 1189.086 | 723.766 | 1119.405 | 933.838 | 1115.244 | 0.171 | 0.045 |

| | | | | | | | | |
|---|---|---|---|---|---|---|---|---|
| Tb927.7.2220 | 277.830 | 310.697 | 207.979 | 241.737 | 315.803 | 272.238 | 0.168 | 0.058 |
| Tb927.10.2250 | 265.427 | 207.131 | 4.991 | 210.150 | 109.240 | 234.631 | 0.166 | 0.019 |
| Tb927.3.1740 | 158.760 | 487.142 | 287.842 | 486.053 | 382.009 | 435.315 | 0.165 | 0.052 |
| Tb927.1.4740 | 4.961 | 26.850 | 1.664 | 24.818 | 32.772 | 14.311 | 0.164 | 0.021 |
| Tb927.11.2245 | 4.961 | 84.387 | 9.983 | 73.488 | 78.123 | 74.882 | 0.161 | 0.035 |
| Tb927.10.14000 | 257.985 | 187.952 | 207.979 | 124.736 | 187.694 | 192.697 | 0.159 | 0.048 |
| Tb927.6.4520 | 27.287 | 379.740 | 480.847 | 290.407 | 391.609 | 340.131 | 0.156 | 0.022 |
| Tb927.3.5620 | 104.186 | 153.430 | 136.434 | 98.629 | 172.467 | 142.775 | 0.153 | 0.041 |
| Tb927.3.3040 | 1959.693 | 1012.641 | 848.553 | 911.511 | 935.824 | 886.937 | 0.152 | 0.045 |
| Tb927.8.4210 | 1371.785 | 444.948 | 429.268 | 438.350 | 337.320 | 429.990 | 0.147 | 0.035 |
| Tb927.10.10980 | 12.403 | 23.015 | 11.647 | 23.529 | 18.538 | 20.301 | 0.147 | 0.021 |
| Tb927.9.1470 | 2.481 | 15.343 | 86.519 | 19.661 | 5.296 | 16.640 | 0.146 | 0.013 |
| Tb927.7.3310 | 62.016 | 130.416 | 169.711 | 125.059 | 115.199 | 113.488 | 0.145 | 0.033 |
| Tb927.9.12830 | 240.621 | 314.532 | 354.396 | 261.721 | 211.860 | 379.736 | 0.145 | 0.042 |
| Tb927.6.490 | 66.977 | 34.522 | 18.302 | 28.686 | 39.062 | 25.959 | 0.144 | 0.021 |
| Tb927.11.4370 | 27.287 | 153.430 | 89.847 | 154.390 | 149.626 | 112.490 | 0.144 | 0.031 |
| Tb927.1.4050 | 54.574 | 452.620 | 336.093 | 442.540 | 390.947 | 396.043 | 0.143 | 0.027 |
| Tb927.10.2750 | 4.961 | 11.507 | 3.328 | 19.661 | 6.621 | 4.992 | 0.142 | 0.013 |
| Tb927.10.11160 | 729.303 | 306.861 | 291.170 | 343.267 | 256.549 | 236.295 | 0.139 | 0.035 |
| Tb927.10.14180 | 1133.645 | 61.372 | 324.447 | 76.067 | 57.599 | 33.614 | 0.138 | 0.026 |
| Tb927.4.5335 | 171.163 | 107.401 | 19.966 | 49.959 | 92.689 | 150.763 | 0.135 | 0.019 |
| Tb927.7.2730 | 210.853 | 222.474 | 311.136 | 239.803 | 209.542 | 159.416 | 0.133 | 0.039 |
| Tb927.5.4220 | 9.922 | 7.672 | 6.655 | 4.835 | 9.269 | 6.989 | 0.126 | 0.012 |
| Tb927.8.7980 | 62.016 | 99.730 | 24.957 | 57.695 | 124.468 | 92.188 | 0.125 | 0.024 |
| Tb927.7.3550 | 416.745 | 483.306 | 540.744 | 399.350 | 447.554 | 484.238 | 0.123 | 0.045 |
| Tb927.8.5110 | 476.280 | 1031.820 | 653.885 | 1039.470 | 888.817 | 918.887 | 0.121 | 0.045 |
| Tb927.8.3610 | 44.651 | 237.817 | 86.519 | 246.894 | 210.536 | 201.017 | 0.116 | 0.032 |
| Tb927.11.14470 | 1232.870 | 636.736 | 382.681 | 455.433 | 746.143 | 561.450 | 0.116 | 0.026 |
| Tb927.8.2610 | 44.651 | 115.073 | 174.702 | 48.670 | 134.730 | 135.453 | 0.115 | 0.018 |
| Tb927.10.12200 | 272.869 | 1143.057 | 459.217 | 1052.041 | 979.851 | 1140.871 | 0.112 | 0.039 |
| Tb927.7.6740 | 9.922 | 92.058 | 83.191 | 131.505 | 58.261 | 65.896 | 0.111 | 0.015 |
| Tb927.6.4430 | 79.380 | 61.372 | 4.991 | 57.372 | 64.882 | 48.257 | 0.111 | 0.013 |
| Tb927.6.3630 | 42.171 | 425.770 | 342.749 | 506.359 | 356.189 | 320.828 | 0.110 | 0.018 |
| Tb927.11.16370 | 191.008 | 180.281 | 49.915 | 245.605 | 127.778 | 128.797 | 0.107 | 0.019 |
| Tb927.3.4500 | 101.706 | 80.551 | 18.302 | 37.389 | 116.523 | 70.888 | 0.104 | 0.015 |
| Tb927.8.4990 | 27.287 | 61.372 | 39.932 | 58.339 | 62.234 | 50.920 | 0.102 | 0.021 |
| Tb927.2.1890 | 12.403 | 210.967 | 274.532 | 180.175 | 161.212 | 248.276 | 0.102 | 0.013 |
| Tb927.11.4530 | 19.845 | 176.445 | 68.217 | 160.191 | 146.647 | 186.706 | 0.101 | 0.021 |
| Tb927.7.2260 | 5742.644 | 467.963 | 3385.892 | 399.028 | 410.478 | 499.547 | 0.101 | 0.033 |
| Tb927.6.3330 | 260.466 | 310.697 | 326.110 | 257.853 | 307.197 | 304.188 | 0.101 | 0.034 |
| Tb927.9.2670 | 163.721 | 157.266 | 329.438 | 120.869 | 128.109 | 191.365 | 0.100 | 0.023 |
| Tb927.10.7770 | 52.093 | 153.430 | 16.638 | 103.141 | 172.798 | 154.091 | 0.098 | 0.019 |
| Tb927.9.13795 | 66.977 | 46.029 | 43.260 | 67.686 | 40.055 | 21.300 | 0.098 | 0.015 |
| Tb927.3.4000 | 2.481 | 11.507 | 1.664 | 8.058 | 11.917 | 12.314 | 0.097 | 0.010 |
| Tb927.11.12640 | 230.698 | 341.383 | 181.357 | 297.820 | 398.561 | 262.919 | 0.094 | 0.028 |
| Tb927.5.4320 | 292.714 | 237.817 | 148.081 | 239.481 | 198.287 | 230.637 | 0.094 | 0.025 |
| Tb927.10.11230 | 344.807 | 667.422 | 352.732 | 490.888 | 783.881 | 605.380 | 0.091 | 0.030 |
| Tb927.1.1240 | 57.054 | 107.401 | 8.319 | 149.877 | 65.544 | 87.196 | 0.090 | 0.013 |
| Tb927.9.6910 | 9.922 | 65.208 | 134.770 | 61.562 | 54.951 | 67.228 | 0.090 | 0.012 |
| Tb927.10.6510 | 235.659 | 149.595 | 153.072 | 197.258 | 98.978 | 125.469 | 0.090 | 0.021 |
| Tb927.4.1890 | 491.164 | 901.404 | 597.315 | 837.378 | 815.329 | 894.592 | 0.086 | 0.033 |
| Tb927.8.7190 | 49.612 | 187.952 | 191.340 | 250.118 | 145.654 | 135.786 | 0.085 | 0.015 |
| Tb927.6.2800 | 434.109 | 233.981 | 212.970 | 214.340 | 214.839 | 233.299 | 0.083 | 0.021 |
| Tb927.9.6130 | 64.496 | 122.744 | 84.855 | 124.414 | 113.213 | 110.160 | 0.082 | 0.021 |
| Tb927.11.12800 | 19.845 | 30.686 | 28.285 | 45.124 | 19.531 | 22.298 | 0.082 | 0.012 |
| Tb927.4.1630 | 171.163 | 207.131 | 455.889 | 182.431 | 187.694 | 217.657 | 0.080 | 0.018 |
| Tb927.9.3590 | 19.845 | 57.536 | 23.294 | 54.794 | 58.923 | 49.921 | 0.077 | 0.015 |
| Tb927.10.580 | 109.147 | 130.416 | 84.855 | 99.918 | 147.309 | 124.138 | 0.075 | 0.019 |
| Tb927.9.2470 | 44.651 | 65.208 | 81.528 | 31.265 | 81.103 | 73.551 | 0.074 | 0.013 |
| Tb927.11.1980 | 54.574 | 517.828 | 294.498 | 476.384 | 490.256 | 511.195 | 0.072 | 0.013 |
| Tb927.9.15630 | 27.287 | 53.701 | 56.570 | 34.488 | 52.634 | 66.229 | 0.071 | 0.013 |
| Tb927.10.10960 | 12.403 | 19.179 | 28.285 | 20.628 | 15.889 | 18.305 | 0.070 | 0.010 |
| Tb927.9.5490 | 14.884 | 149.595 | 51.579 | 188.233 | 105.930 | 133.789 | 0.069 | 0.013 |
| Tb927.3.5580 | 2.481 | 80.551 | 1.664 | 75.744 | 71.834 | 82.870 | 0.068 | 0.013 |
| Tb927.4.1190 | 186.047 | 134.252 | 98.166 | 141.175 | 150.950 | 92.521 | 0.066 | 0.015 |
| Tb927.11.11690 | 265.427 | 479.470 | 276.196 | 428.036 | 427.692 | 518.517 | 0.066 | 0.022 |
| Tb927.11.8790 | 86.822 | 149.595 | 21.630 | 62.852 | 218.149 | 148.433 | 0.064 | 0.010 |
| Tb927.8.4970 | 32.248 | 57.536 | 39.932 | 58.984 | 58.261 | 47.925 | 0.064 | 0.013 |
| Tb927.10.9280 | 24.806 | 38.358 | 91.511 | 48.347 | 18.538 | 43.265 | 0.063 | 0.009 |
| Tb927.8.6600 | 91.783 | 126.580 | 4.991 | 152.133 | 105.930 | 105.501 | 0.063 | 0.008 |
| Tb927.4.4060 | 71.938 | 99.730 | 94.838 | 115.389 | 103.944 | 67.228 | 0.062 | 0.013 |
| Tb927.11.2970 | 109.147 | 333.711 | 141.425 | 285.572 | 365.789 | 308.514 | 0.061 | 0.018 |
| Tb927.11.14550 | 260.466 | 103.566 | 24.957 | 144.720 | 61.903 | 91.523 | 0.059 | 0.008 |
| Tb927.3.1240 | 138.915 | 168.773 | 43.260 | 159.869 | 166.839 | 159.416 | 0.059 | 0.012 |
| Tb927.5.720 | 168.682 | 233.981 | 38.268 | 224.977 | 199.943 | 249.274 | 0.058 | 0.011 |
| Tb927.11.16290 | 71.938 | 164.938 | 128.115 | 121.836 | 175.446 | 178.386 | 0.057 | 0.013 |
| Tb927.10.10800 | 183.566 | 291.518 | 259.557 | 303.300 | 283.031 | 254.599 | 0.057 | 0.016 |
| Tb927.10.2220 | 24.806 | 191.788 | 336.093 | 196.613 | 127.116 | 229.639 | 0.056 | 0.008 |
| Tb927.5.590 | 300.155 | 709.616 | 603.970 | 752.609 | 654.779 | 641.324 | 0.055 | 0.015 |
| Tb927.11.7590 | 1510.700 | 38.358 | 304.481 | 26.430 | 39.062 | 45.595 | 0.051 | 0.008 |
| Tb927.11.10150 | 1227.909 | 640.572 | 883.493 | 655.914 | 505.484 | 694.240 | 0.050 | 0.015 |

| | | | | | | | | |
|---|---|---|---|---|---|---|---|---|
| Tb927.3.4680 | 47.132 | 130.416 | 254.566 | 91.538 | 142.674 | 143.774 | 0.050 | 0.008 |
| Tb927.9.8510 | 14.884 | 126.580 | 108.149 | 97.017 | 167.171 | 103.171 | 0.048 | 0.007 |
| Tb927.8.3380 | 81.861 | 99.730 | 79.864 | 113.133 | 72.827 | 104.169 | 0.044 | 0.011 |
| Tb927.8.7920 | 91.783 | 122.744 | 129.779 | 107.009 | 123.805 | 126.468 | 0.044 | 0.011 |
| Tb927.4.1450 | 19.845 | 118.909 | 174.702 | 169.861 | 100.964 | 77.212 | 0.036 | 0.004 |
| Tb927.11.10530 | 168.682 | 69.044 | 1.664 | 90.249 | 59.254 | 52.917 | 0.033 | 0.003 |
| Tb927.10.340 | 29.767 | 122.744 | 78.200 | 58.662 | 161.212 | 140.446 | 0.031 | 0.005 |
| Tb927.6.3570 | 406.822 | 444.948 | 427.604 | 451.565 | 431.664 | 423.001 | 0.031 | 0.011 |
| Tb927.4.5200 | 101.706 | 92.058 | 4.991 | 103.464 | 58.592 | 108.496 | 0.030 | 0.003 |
| Tb927.11.14690 | 386.977 | 322.204 | 349.404 | 294.920 | 328.051 | 324.822 | 0.028 | 0.010 |
| Tb927.6.4510 | 66.977 | 187.952 | 61.562 | 199.514 | 109.240 | 244.282 | 0.028 | 0.006 |
| Tb927.8.3080 | 14.884 | 38.358 | 143.089 | 46.414 | 18.538 | 47.925 | 0.028 | 0.003 |
| Tb927.11.13410 | 369.613 | 368.233 | 382.681 | 452.532 | 355.858 | 279.227 | 0.022 | 0.006 |
| Tb927.3.2280 | 94.264 | 268.503 | 237.928 | 160.836 | 356.189 | 276.232 | 0.022 | 0.004 |
| Tb927.11.14740 | 372.094 | 372.069 | 455.889 | 281.382 | 410.478 | 407.692 | 0.022 | 0.006 |
| Tb927.8.5010 | 17.364 | 57.536 | 31.613 | 61.240 | 55.944 | 52.917 | 0.021 | 0.003 |
| Tb927.8.2460 | 69.457 | 149.595 | 189.676 | 161.803 | 149.626 | 131.127 | 0.020 | 0.004 |
| Tb927.10.9870 | 186.047 | 134.252 | 296.162 | 118.935 | 136.054 | 142.775 | 0.018 | 0.004 |
| Tb927.11.14490 | 17.364 | 34.522 | 1.664 | 53.182 | 21.848 | 27.623 | 0.013 | 0.001 |
| Tb927.6.4310 | 76.899 | 30.686 | 126.451 | 11.926 | 27.145 | 52.251 | 0.012 | 0.001 |
| Tb927.1.5030 | 989.769 | 241.653 | 950.046 | 183.076 | 289.983 | 248.276 | 0.007 | 0.002 |
| Tb927.8.3480 | 4.961 | 126.580 | 16.638 | 136.340 | 117.185 | 124.804 | 0.005 | 0.001 |
| Tb927.10.4960 | 62.016 | 46.029 | 63.225 | 56.405 | 53.627 | 27.623 | 0.004 | 0.001 |
| Tb927.11.16980 | 225.737 | 847.703 | 788.655 | 817.394 | 806.722 | 911.232 | 0.004 | 0.001 |
| Tb927.7.6180 | 156.279 | 126.580 | 186.349 | 145.365 | 113.213 | 120.810 | 0.001 | 0.000 |
| Tb927.10.1720 | 62.016 | 126.580 | 156.400 | 141.497 | 93.682 | 144.439 | 0.000 | 0.000 |
| Tb927.1.2580 | 37.209 | 118.909 | 24.957 | 128.282 | 130.757 | 98.179 | -0.002 | 0.000 |
| Tb927.11.2060 | 186.047 | 107.401 | 131.442 | 127.637 | 105.268 | 89.859 | -0.003 | 0.000 |
| Tb927.11.13290 | 94.264 | 49.865 | 171.374 | 45.447 | 59.254 | 45.262 | -0.004 | 0.001 |
| Tb927.8.7110 | 260.466 | 613.722 | 475.855 | 543.103 | 738.199 | 565.776 | -0.005 | 0.001 |
| Tb927.3.5340 | 230.698 | 276.175 | 197.996 | 173.729 | 271.445 | 387.057 | -0.006 | 0.001 |
| Tb927.11.11950 | 79.380 | 69.044 | 109.813 | 83.802 | 76.468 | 47.925 | -0.007 | 0.001 |
| Tb927.7.3920 | 431.629 | 475.634 | 193.004 | 476.061 | 500.849 | 459.277 | -0.009 | 0.002 |
| Tb927.11.15650 | 29.767 | 46.029 | 3.328 | 64.141 | 34.427 | 40.603 | -0.011 | 0.001 |
| Tb927.10.12830 | 96.744 | 118.909 | 161.391 | 146.009 | 86.730 | 126.800 | -0.011 | 0.002 |
| Tb927.6.4200 | 11562.188 | 245.489 | 386.008 | 263.010 | 240.990 | 241.620 | -0.018 | 0.002 |
| Tb927.2.2200 | 9.922 | 30.686 | 9.983 | 56.405 | 21.517 | 15.309 | -0.018 | 0.002 |
| Tb927.4.2930 | 91.783 | 126.580 | 159.728 | 136.018 | 145.985 | 102.838 | -0.019 | 0.004 |
| Tb927.3.4080 | 181.086 | 161.102 | 229.608 | 153.100 | 132.081 | 204.678 | -0.019 | 0.004 |
| Tb927.9.11640 | 14.884 | 76.715 | 1.664 | 44.802 | 93.351 | 95.183 | -0.020 | 0.002 |
| Tb927.11.10410 | 22.326 | 126.580 | 232.936 | 113.133 | 148.633 | 123.472 | -0.021 | 0.002 |
| Tb927.11.11610 | 74.419 | 53.701 | 161.391 | 11.603 | 63.889 | 88.195 | -0.023 | 0.003 |
| Tb927.10.810 | 126.512 | 88.223 | 29.949 | 60.595 | 106.923 | 102.172 | -0.027 | 0.004 |
| Tb927.10.12260 | 540.776 | 387.412 | 848.553 | 332.631 | 418.754 | 432.985 | -0.027 | 0.008 |
| Tb927.8.6590 | 208.372 | 276.175 | 191.340 | 234.324 | 273.100 | 337.136 | -0.028 | 0.008 |
| Tb927.9.14330 | 945.118 | 1169.907 | 1033.238 | 1139.389 | 1219.186 | 1220.412 | -0.028 | 0.011 |
| Tb927.10.7060 | 4.961 | 80.551 | 103.157 | 146.654 | 63.558 | 36.276 | -0.029 | 0.003 |
| Tb927.7.1880 | 131.473 | 176.445 | 61.562 | 176.629 | 167.171 | 198.354 | -0.035 | 0.008 |
| Tb927.9.15030 | 44.651 | 46.029 | 6.655 | 9.669 | 81.103 | 50.920 | -0.037 | 0.003 |
| Tb927.11.700 | 312.559 | 563.857 | 642.238 | 562.120 | 513.429 | 661.625 | -0.038 | 0.010 |
| Tb927.9.13250 | 66.977 | 88.223 | 83.191 | 62.207 | 104.275 | 105.501 | -0.039 | 0.009 |
| Tb927.4.430 | 59.535 | 61.372 | 14.974 | 59.951 | 82.427 | 47.259 | -0.043 | 0.007 |
| Tb927.7.5200 | 17696.771 | 272.339 | 386.008 | 224.010 | 315.472 | 306.185 | -0.050 | 0.006 |
| Tb927.10.7560 | 3190.082 | 7.672 | 1647.191 | 0.322 | 15.889 | 7.655 | -0.052 | 0.005 |
| Tb927.7.4580 | 62.016 | 92.058 | 39.932 | 102.819 | 108.578 | 74.882 | -0.052 | 0.012 |
| Tb927.11.3960 | 1629.770 | 421.934 | 279.523 | 415.144 | 486.615 | 412.018 | -0.054 | 0.010 |
| Tb927.10.9060 | 635.040 | 1231.279 | 707.127 | 1308.605 | 1251.958 | 1279.652 | -0.056 | 0.021 |
| Tb927.2.160 | 39.690 | 42.193 | 29.949 | 35.455 | 53.958 | 42.267 | -0.057 | 0.011 |
| Tb927.2.1720 | 59.535 | 191.788 | 234.600 | 216.919 | 207.887 | 173.727 | -0.057 | 0.011 |
| Tb927.11.6060 | 64.496 | 19.179 | 41.596 | 19.661 | 11.255 | 28.954 | -0.057 | 0.008 |
| Tb927.4.2610 | 138.915 | 11.507 | 131.442 | 6.769 | 19.200 | 9.984 | -0.058 | 0.008 |
| Tb927.3.2500 | 42.171 | 118.909 | 222.953 | 95.406 | 154.260 | 122.474 | -0.061 | 0.010 |
| Tb927.6.1190 | 34.729 | 310.697 | 34.940 | 315.870 | 292.631 | 364.759 | -0.062 | 0.018 |
| Tb927.11.6380 | 69.457 | 226.310 | 251.238 | 199.514 | 232.053 | 278.561 | -0.065 | 0.013 |
| Tb927.3.2650 | 104.186 | 199.460 | 395.991 | 183.076 | 181.074 | 261.921 | -0.065 | 0.013 |
| Tb927.3.890 | 131.473 | 161.102 | 88.183 | 183.398 | 158.564 | 163.742 | -0.065 | 0.017 |
| Tb927.3.4250 | 511.009 | 817.017 | 893.476 | 840.601 | 937.479 | 792.752 | -0.069 | 0.021 |
| Tb927.11.7212 | 156.279 | 141.923 | 118.132 | 166.960 | 158.564 | 122.141 | -0.072 | 0.019 |
| Tb927.7.750 | 14.884 | 126.580 | 186.349 | 136.018 | 121.488 | 142.110 | -0.074 | 0.011 |
| Tb927.4.780 | 79.380 | 126.580 | 36.604 | 123.770 | 118.840 | 157.086 | -0.074 | 0.016 |
| Tb927.8.3570 | 47.132 | 61.372 | 23.294 | 98.629 | 43.365 | 52.584 | -0.080 | 0.013 |
| Tb927.7.6210 | 158.760 | 249.324 | 252.902 | 326.507 | 245.956 | 218.323 | -0.080 | 0.021 |
| Tb927.9.10790 | 69.457 | 46.029 | 108.149 | 42.868 | 67.199 | 35.943 | -0.080 | 0.015 |
| Tb927.4.4540 | 94.264 | 72.879 | 13.311 | 60.595 | 67.199 | 103.504 | -0.081 | 0.012 |
| Tb927.9.10490 | 37.209 | 80.551 | 84.855 | 128.604 | 56.606 | 70.556 | -0.082 | 0.014 |
| Tb927.3.3480 | 124.031 | 191.788 | 399.319 | 151.166 | 281.376 | 178.719 | -0.087 | 0.017 |
| Tb927.9.10500 | 1064.188 | 560.021 | 357.723 | 548.583 | 561.428 | 675.936 | -0.088 | 0.021 |
| Tb927.8.4330 | 295.194 | 456.456 | 740.404 | 500.557 | 592.876 | 364.426 | -0.090 | 0.021 |
| Tb927.2.4670 | 453.954 | 648.244 | 440.915 | 515.062 | 698.144 | 858.316 | -0.091 | 0.029 |
| Tb927.3.4420 | 2.481 | 172.609 | 74.872 | 197.902 | 175.777 | 179.717 | -0.096 | 0.013 |
| Tb927.3.4430 | 119.070 | 226.310 | 101.494 | 233.357 | 224.439 | 270.241 | -0.101 | 0.032 |

| | | | | | | | | |
|---|---|---|---|---|---|---|---|---|
| Tb927.1.2370 | 62.016 | 69.044 | 61.562 | 95.728 | 60.248 | 66.229 | -0.101 | 0.022 |
| Tb927.1.2780 | 32.248 | 30.686 | 18.302 | 48.992 | 34.427 | 15.642 | -0.106 | 0.015 |
| Tb927.5.3590 | 54.574 | 72.879 | 1.664 | 72.521 | 71.172 | 91.855 | -0.107 | 0.013 |
| Tb927.3.3540 | 538.295 | 222.474 | 419.285 | 273.969 | 193.322 | 251.937 | -0.108 | 0.034 |
| Tb927.3.4030 | 994.730 | 1749.107 | 1863.488 | 2017.378 | 1739.235 | 1898.678 | -0.108 | 0.035 |
| Tb927.7.3180 | 173.644 | 694.273 | 505.804 | 685.567 | 763.026 | 797.079 | -0.109 | 0.027 |
| Tb927.7.6020 | 66.977 | 107.401 | 4.991 | 99.918 | 133.405 | 114.154 | -0.109 | 0.015 |
| Tb927.7.6360 | 52.093 | 53.701 | 1.664 | 64.141 | 38.069 | 71.554 | -0.109 | 0.013 |
| Tb927.11.16860 | 406.822 | 337.547 | 178.030 | 339.721 | 297.266 | 457.280 | -0.112 | 0.028 |
| Tb927.7.5110 | 7.442 | 222.474 | 193.004 | 255.919 | 229.073 | 236.960 | -0.113 | 0.015 |
| Tb927.1.1790 | 468.838 | 406.591 | 615.617 | 419.978 | 519.387 | 382.065 | -0.115 | 0.040 |
| Tb927.9.14230 | 7.442 | 23.015 | 211.306 | 60.595 | 9.931 | 4.327 | -0.117 | 0.011 |
| Tb927.11.8220 | 414.264 | 134.252 | 108.149 | 208.216 | 141.350 | 87.196 | -0.117 | 0.021 |
| Tb927.10.15460 | 69.457 | 180.281 | 181.357 | 205.316 | 182.729 | 198.687 | -0.118 | 0.028 |
| Tb927.10.14240 | 434.109 | 621.393 | 785.327 | 676.542 | 684.903 | 662.291 | -0.118 | 0.039 |
| Tb927.8.2730 | 248.062 | 176.445 | 567.366 | 209.828 | 173.460 | 191.698 | -0.119 | 0.031 |
| Tb927.6.3720 | 166.202 | 184.117 | 128.115 | 197.902 | 171.474 | 230.970 | -0.120 | 0.037 |
| Tb927.5.900 | 34.729 | 38.358 | 36.604 | 26.430 | 56.937 | 41.934 | -0.123 | 0.021 |
| Tb927.10.1300 | 22.326 | 30.686 | 108.149 | 29.008 | 38.400 | 32.948 | -0.124 | 0.018 |
| Tb927.9.15530 | 17.364 | 26.850 | 6.655 | 9.347 | 47.006 | 31.617 | -0.127 | 0.015 |
| Tb927.11.14170 | 24.806 | 80.551 | 169.711 | 94.761 | 35.420 | 133.789 | -0.127 | 0.018 |
| Tb927.11.6670 | 12.403 | 42.193 | 14.974 | 77.356 | 53.296 | 7.655 | -0.128 | 0.015 |
| Tb927.10.14830 | 19.845 | 7.672 | 9.983 | 12.248 | 5.959 | 6.989 | -0.131 | 0.013 |
| Tb927.11.4800 | 136.434 | 245.489 | 227.945 | 223.365 | 269.790 | 314.172 | -0.133 | 0.039 |
| Tb927.7.1620 | 255.504 | 222.474 | 234.600 | 200.481 | 257.542 | 275.899 | -0.137 | 0.045 |
| Tb927.11.5140 | 2520.314 | 345.219 | 693.817 | 398.061 | 419.747 | 321.494 | -0.138 | 0.031 |
| Tb927.5.4130 | 141.396 | 65.208 | 84.855 | 128.604 | 52.634 | 35.611 | -0.149 | 0.026 |
| Tb927.10.11610 | 272.869 | 126.580 | 14.974 | 94.761 | 174.453 | 152.094 | -0.150 | 0.020 |
| Tb927.10.11510 | 7.442 | 11.507 | 21.630 | 17.405 | 12.248 | 8.653 | -0.150 | 0.016 |
| Tb927.11.8780 | 138.915 | 195.624 | 89.847 | 197.258 | 224.439 | 232.634 | -0.157 | 0.048 |
| Tb927.6.3120 | 4.961 | 222.474 | 173.038 | 262.366 | 256.880 | 224.979 | -0.157 | 0.021 |
| Tb927.11.3470 | 255.504 | 414.262 | 354.396 | 383.879 | 503.829 | 499.214 | -0.158 | 0.055 |
| Tb927.3.4370 | 116.589 | 103.566 | 128.115 | 121.513 | 126.454 | 99.177 | -0.160 | 0.047 |
| Tb927.5.1260 | 148.837 | 88.223 | 113.140 | 80.901 | 74.482 | 140.446 | -0.161 | 0.039 |
| Tb927.8.4910 | 362.171 | 253.160 | 133.106 | 278.159 | 252.245 | 319.164 | -0.162 | 0.041 |
| Tb927.11.13130 | 109.147 | 195.624 | 211.306 | 226.588 | 211.529 | 219.321 | -0.164 | 0.047 |
| Tb927.2.4560 | 7.442 | 76.715 | 4.991 | 152.133 | 63.889 | 41.934 | -0.165 | 0.027 |
| Tb927.9.8190 | 37.209 | 207.131 | 214.634 | 216.274 | 255.556 | 225.645 | -0.167 | 0.032 |
| Tb927.10.6800 | 49.612 | 69.044 | 567.366 | 58.017 | 71.172 | 103.504 | -0.168 | 0.024 |
| Tb927.11.7400 | 312.559 | 375.905 | 430.932 | 552.450 | 312.162 | 407.026 | -0.173 | 0.054 |
| Tb927.5.2590 | 245.582 | 506.320 | 222.953 | 536.335 | 575.662 | 605.713 | -0.177 | 0.073 |
| Tb927.9.14410 | 62.016 | 241.653 | 154.736 | 281.060 | 298.259 | 242.285 | -0.181 | 0.048 |
| Tb927.5.3960 | 1205.583 | 767.152 | 2447.492 | 844.147 | 990.775 | 775.446 | -0.182 | 0.058 |
| Tb927.10.6210 | 39.690 | 80.551 | 64.889 | 73.810 | 52.634 | 147.767 | -0.182 | 0.036 |
| Tb927.2.4470 | 481.241 | 544.678 | 767.025 | 551.161 | 637.565 | 668.281 | -0.185 | 0.066 |
| Tb927.2.4445 | 136.434 | 23.015 | 6.655 | 6.446 | 33.434 | 38.606 | -0.185 | 0.019 |
| Tb927.3.3280 | 62.016 | 145.759 | 204.651 | 160.514 | 145.654 | 191.033 | -0.185 | 0.041 |
| Tb927.7.2750 | 191.008 | 103.566 | 229.608 | 150.522 | 104.937 | 98.179 | -0.187 | 0.054 |
| Tb927.11.7695 | 2.481 | 19.179 | 1.664 | 3.223 | 54.951 | 7.322 | -0.187 | 0.016 |
| Tb927.6.1180 | 89.302 | 157.266 | 176.366 | 202.737 | 141.019 | 194.361 | -0.190 | 0.050 |
| Tb927.2.3970 | 193.489 | 356.726 | 552.391 | 419.334 | 347.582 | 454.285 | -0.190 | 0.049 |
| Tb927.5.2790 | 79.380 | 203.295 | 164.719 | 257.208 | 204.246 | 234.631 | -0.191 | 0.054 |
| Tb927.5.2780 | 136.434 | 69.044 | 123.123 | 49.314 | 107.585 | 79.541 | -0.191 | 0.045 |
| Tb927.10.10700 | 503.567 | 429.605 | 229.608 | 441.251 | 497.539 | 532.495 | -0.191 | 0.057 |
| Tb927.11.10600 | 2.481 | 115.073 | 11.647 | 77.356 | 186.039 | 131.127 | -0.193 | 0.038 |
| Tb927.7.4540 | 173.644 | 184.117 | 194.668 | 175.340 | 233.377 | 222.650 | -0.193 | 0.065 |
| Tb927.8.3470 | 141.396 | 161.102 | 106.485 | 174.051 | 204.246 | 175.058 | -0.195 | 0.063 |
| Tb927.9.7110 | 74.419 | 191.788 | 14.974 | 157.613 | 209.211 | 292.872 | -0.197 | 0.039 |
| Tb927.9.9870 | 17.364 | 164.938 | 51.579 | 138.596 | 216.163 | 213.664 | -0.200 | 0.047 |
| Tb927.7.1240 | 22.326 | 49.865 | 49.915 | 56.083 | 71.503 | 44.264 | -0.200 | 0.039 |
| Tb927.10.3780 | 94.264 | 253.160 | 261.221 | 343.589 | 290.645 | 238.292 | -0.200 | 0.050 |
| Tb927.1.730 | 52.093 | 53.701 | 74.872 | 64.786 | 47.668 | 72.885 | -0.202 | 0.046 |
| Tb927.10.7410 | 153.799 | 126.580 | 133.106 | 175.018 | 131.419 | 130.794 | -0.203 | 0.063 |
| Tb927.7.4700 | 359.690 | 237.817 | 194.668 | 336.821 | 236.356 | 248.609 | -0.204 | 0.060 |
| Tb927.10.9200 | 62.016 | 161.102 | 99.830 | 215.952 | 215.170 | 126.135 | -0.205 | 0.055 |
| Tb927.3.5230 | 34.729 | 314.532 | 391.000 | 364.540 | 379.361 | 344.458 | -0.206 | 0.035 |
| Tb927.5.480 | 39.690 | 65.208 | 24.957 | 39.645 | 71.503 | 114.819 | -0.208 | 0.040 |
| Tb927.4.2130 | 57.054 | 65.208 | 16.638 | 78.968 | 80.109 | 66.895 | -0.208 | 0.040 |
| Tb927.3.3270 | 255.504 | 164.938 | 116.468 | 133.439 | 244.301 | 194.361 | -0.209 | 0.052 |
| Tb927.4.4810 | 181.086 | 184.117 | 544.072 | 266.233 | 162.536 | 212.000 | -0.214 | 0.050 |
| Tb927.10.14810 | 79.380 | 69.044 | 18.302 | 99.918 | 52.634 | 87.862 | -0.215 | 0.039 |
| Tb927.11.13750 | 352.249 | 287.682 | 257.893 | 335.209 | 321.762 | 346.455 | -0.217 | 0.084 |
| Tb927.6.3700 | 52.093 | 72.879 | 111.477 | 110.877 | 68.523 | 74.882 | -0.218 | 0.048 |
| Tb927.4.2810 | 377.055 | 176.445 | 16.638 | 288.796 | 194.646 | 134.122 | -0.222 | 0.031 |
| Tb927.4.4410 | 240.621 | 249.324 | 364.379 | 338.110 | 221.460 | 313.506 | -0.223 | 0.072 |
| Tb927.10.14950 | 1292.405 | 966.612 | 950.046 | 1224.802 | 1124.180 | 1041.694 | -0.226 | 0.095 |
| Tb927.10.12290 | 158.760 | 138.087 | 256.230 | 134.406 | 182.729 | 168.402 | -0.229 | 0.069 |
| Tb927.9.9640 | 12.403 | 76.715 | 6.655 | 102.174 | 111.226 | 56.910 | -0.232 | 0.049 |
| Tb927.10.2870 | 54.574 | 84.387 | 64.889 | 122.803 | 117.185 | 58.242 | -0.236 | 0.055 |
| Tb927.10.2980 | 81.861 | 195.624 | 91.511 | 257.531 | 215.832 | 218.323 | -0.237 | 0.085 |
| Tb927.3.5490 | 327.442 | 544.678 | 291.170 | 628.195 | 684.572 | 613.368 | -0.237 | 0.105 |

| | | | | | | | | |
|---|---|---|---|---|---|---|---|---|
| Tb927.10.8690 | 57.054 | 38.358 | 94.838 | 33.521 | 63.558 | 38.606 | -0.238 | 0.048 |
| Tb927.3.2770 | 359.690 | 402.755 | 662.204 | 586.616 | 425.043 | 413.349 | -0.238 | 0.077 |
| Tb927.11.11330 | 218.295 | 69.044 | 143.089 | 58.984 | 94.675 | 90.857 | -0.239 | 0.062 |
| Tb927.7.5920 | 228.217 | 195.624 | 153.072 | 224.332 | 201.929 | 267.912 | -0.242 | 0.082 |
| Tb927.4.700 | 64.496 | 72.879 | 211.306 | 100.563 | 74.482 | 83.868 | -0.244 | 0.051 |
| Tb927.3.4390 | 4.961 | 15.343 | 1.664 | 7.091 | 17.545 | 29.953 | -0.246 | 0.027 |
| Tb927.10.1030 | 37.209 | 46.029 | 4.991 | 47.058 | 52.303 | 64.565 | -0.247 | 0.039 |
| Tb927.3.2820 | 39.690 | 69.044 | 206.315 | 85.736 | 94.344 | 66.229 | -0.250 | 0.046 |
| Tb927.9.9140 | 7.442 | 11.507 | 59.898 | 14.182 | 9.931 | 16.973 | -0.251 | 0.028 |
| Tb927.6.3770 | 12.403 | 103.566 | 84.855 | 193.390 | 85.406 | 91.190 | -0.252 | 0.042 |
| Tb927.11.9180 | 1106.358 | 364.397 | 653.885 | 443.830 | 421.071 | 439.308 | -0.255 | 0.094 |
| Tb927.10.11520 | 19.845 | 53.701 | 103.157 | 41.579 | 86.399 | 64.232 | -0.255 | 0.042 |
| Tb927.5.4330 | 151.318 | 333.711 | 395.991 | 342.945 | 453.181 | 400.370 | -0.257 | 0.072 |
| Tb927.7.4730 | 446.512 | 207.131 | 128.115 | 227.233 | 250.259 | 266.913 | -0.261 | 0.063 |
| Tb927.1.1770 | 91.783 | 103.566 | 229.608 | 101.207 | 132.743 | 138.449 | -0.261 | 0.065 |
| Tb927.11.16340 | 1235.351 | 184.117 | 389.336 | 232.390 | 235.032 | 194.694 | -0.262 | 0.067 |
| Tb927.11.7860 | 2282.174 | 590.707 | 306.145 | 801.279 | 696.158 | 628.677 | -0.263 | 0.051 |
| Tb927.9.2120 | 223.256 | 203.295 | 178.030 | 273.969 | 280.052 | 179.051 | -0.265 | 0.089 |
| Tb927.10.13740 | 602.792 | 345.219 | 189.676 | 390.003 | 474.698 | 381.067 | -0.266 | 0.069 |
| Tb927.7.4100 | 582.947 | 241.653 | 3334.313 | 259.787 | 302.231 | 312.175 | -0.270 | 0.057 |
| Tb927.11.3510 | 1607.444 | 425.770 | 216.298 | 633.996 | 482.643 | 425.330 | -0.272 | 0.052 |
| Tb927.6.570 | 104.186 | 249.324 | 301.153 | 329.730 | 367.113 | 206.342 | -0.272 | 0.067 |
| Tb927.11.11700 | 24.806 | 80.551 | 109.813 | 46.091 | 160.881 | 85.199 | -0.274 | 0.046 |
| Tb927.11.6390 | 295.194 | 226.310 | 249.574 | 366.796 | 259.197 | 196.025 | -0.276 | 0.090 |
| Tb927.11.10420 | 62.016 | 19.179 | 3.328 | 43.513 | 13.903 | 12.314 | -0.277 | 0.029 |
| Tb927.9.9090 | 124.031 | 253.160 | 181.357 | 369.697 | 229.735 | 321.161 | -0.278 | 0.092 |
| Tb927.9.8490 | 66.977 | 49.865 | 36.604 | 49.314 | 69.516 | 62.568 | -0.278 | 0.063 |
| Tb927.1.1420 | 148.837 | 280.011 | 174.702 | 363.895 | 365.789 | 289.211 | -0.279 | 0.109 |
| Tb927.8.2380 | 24.806 | 3.836 | 28.285 | 0.322 | 0.331 | 13.312 | -0.279 | 0.018 |
| Tb927.11.1670 | 114.109 | 222.474 | 121.460 | 260.754 | 240.328 | 309.180 | -0.280 | 0.106 |
| Tb927.11.4590 | 44.651 | 199.460 | 86.519 | 219.175 | 215.170 | 292.872 | -0.281 | 0.086 |
| Tb927.5.2690 | 32126.560 | 652.079 | 625.600 | 962.114 | 699.468 | 715.873 | -0.281 | 0.039 |
| Tb927.11.10020 | 2329.306 | 425.770 | 688.825 | 615.302 | 435.305 | 502.542 | -0.282 | 0.073 |
| Tb927.2.1080 | 193.489 | 329.875 | 209.642 | 335.209 | 437.292 | 431.654 | -0.283 | 0.114 |
| Tb927.10.8200 | 223.256 | 107.401 | 257.893 | 88.315 | 160.881 | 143.774 | -0.286 | 0.086 |
| Tb927.3.4830 | 19.845 | 122.744 | 1.664 | 169.538 | 113.875 | 166.405 | -0.289 | 0.055 |
| Tb927.11.6090 | 22.326 | 176.445 | 297.825 | 186.299 | 284.686 | 177.055 | -0.292 | 0.047 |
| Tb927.8.720 | 52.093 | 103.566 | 149.745 | 151.811 | 105.268 | 123.472 | -0.293 | 0.069 |
| Tb927.3.1920 | 178.605 | 141.923 | 489.166 | 276.225 | 104.275 | 141.111 | -0.293 | 0.065 |
| Tb927.10.4860 | 69.457 | 76.715 | 123.123 | 102.497 | 83.751 | 96.515 | -0.297 | 0.082 |
| Tb927.3.3900 | 248.062 | 299.189 | 168.047 | 355.515 | 431.995 | 315.503 | -0.297 | 0.109 |
| Tb927.11.12660 | 12.403 | 161.102 | 36.604 | 248.184 | 155.915 | 190.367 | -0.299 | 0.077 |
| Tb927.11.5640 | 186.047 | 329.875 | 19.966 | 409.986 | 377.044 | 430.988 | -0.300 | 0.055 |
| Tb927.2.2180 | 434.109 | 172.609 | 186.349 | 91.216 | 247.611 | 298.863 | -0.300 | 0.066 |
| Tb927.11.13450 | 2602.174 | 456.456 | 1805.254 | 679.765 | 504.822 | 501.877 | -0.301 | 0.121 |
| Tb927.7.5250 | 171.163 | 222.474 | 376.025 | 307.812 | 229.404 | 285.550 | -0.302 | 0.091 |
| Tb927.7.1490 | 57.054 | 84.387 | 9.983 | 74.455 | 119.833 | 117.815 | -0.302 | 0.055 |
| Tb927.10.4510 | 612.714 | 655.915 | 574.021 | 750.353 | 812.349 | 863.308 | -0.302 | 0.148 |
| Tb927.11.8430 | 71.938 | 23.015 | 71.545 | 34.810 | 23.172 | 27.290 | -0.305 | 0.062 |
| Tb927.9.1120 | 94.264 | 195.624 | 292.834 | 204.349 | 249.266 | 271.572 | -0.305 | 0.079 |
| Tb927.3.5100 | 141.396 | 149.595 | 163.055 | 82.513 | 267.142 | 205.676 | -0.307 | 0.074 |
| Tb927.7.4645 | 69.457 | 61.372 | 31.613 | 114.745 | 67.199 | 45.928 | -0.308 | 0.062 |
| Tb927.3.5360 | 104.186 | 72.879 | 34.940 | 110.877 | 118.840 | 40.936 | -0.308 | 0.058 |
| Tb927.11.1820 | 178.605 | 99.730 | 41.596 | 128.604 | 143.336 | 98.512 | -0.308 | 0.064 |
| Tb927.10.10890 | 4.961 | 15.343 | 13.311 | 24.818 | 15.558 | 16.640 | -0.309 | 0.041 |
| Tb927.8.2520 | 195.969 | 276.175 | 299.489 | 387.424 | 326.065 | 315.503 | -0.313 | 0.118 |
| Tb927.11.10840 | 315.039 | 352.890 | 174.702 | 397.738 | 421.402 | 495.886 | -0.313 | 0.111 |
| Tb927.10.3520 | 111.628 | 61.372 | 6.655 | 102.497 | 63.889 | 62.568 | -0.314 | 0.045 |
| Tb927.7.580 | 2564.965 | 529.335 | 1327.735 | 661.393 | 694.502 | 620.690 | -0.316 | 0.117 |
| Tb927.6.1680 | 17.364 | 118.909 | 149.745 | 196.935 | 133.405 | 114.154 | -0.317 | 0.055 |
| Tb927.11.1310 | 352.249 | 134.252 | 242.919 | 140.852 | 159.557 | 201.683 | -0.318 | 0.108 |
| Tb927.7.7410 | 176.124 | 210.967 | 555.719 | 323.928 | 287.335 | 178.386 | -0.319 | 0.079 |
| Tb927.10.680 | 389.458 | 356.726 | 163.055 | 405.796 | 400.547 | 529.167 | -0.320 | 0.096 |
| Tb927.10.11990 | 47.132 | 26.850 | 1.664 | 23.207 | 40.055 | 37.275 | -0.320 | 0.038 |
| Tb927.5.2550 | 37.209 | 46.029 | 1.664 | 41.257 | 40.055 | 91.190 | -0.321 | 0.041 |
| Tb927.10.8920 | 12.403 | 153.430 | 84.855 | 158.257 | 195.970 | 220.985 | -0.322 | 0.063 |
| Tb927.10.3030 | 69.457 | 187.952 | 76.536 | 275.258 | 215.170 | 216.326 | -0.326 | 0.120 |
| Tb927.11.4780 | 203.411 | 199.460 | 39.932 | 249.473 | 211.529 | 289.544 | -0.327 | 0.071 |
| Tb927.10.2890 | 436.590 | 387.412 | 321.119 | 528.921 | 439.609 | 490.894 | -0.329 | 0.141 |
| Tb927.8.6500 | 188.527 | 141.923 | 43.260 | 124.092 | 190.343 | 220.320 | -0.329 | 0.070 |
| Tb927.11.8700 | 7.442 | 72.879 | 133.106 | 62.852 | 107.916 | 103.837 | -0.329 | 0.048 |
| Tb927.10.6640 | 84.341 | 42.193 | 39.932 | 65.430 | 56.606 | 36.942 | -0.329 | 0.069 |
| Tb927.6.460 | 54.574 | 23.015 | 23.294 | 28.364 | 32.110 | 26.292 | -0.330 | 0.058 |
| Tb927.6.2720 | 200.931 | 42.193 | 21.630 | 40.612 | 52.303 | 66.562 | -0.333 | 0.051 |
| Tb927.9.13990 | 384.497 | 556.185 | 683.834 | 698.137 | 729.923 | 674.938 | -0.334 | 0.130 |
| Tb927.10.4920 | 96.744 | 122.744 | 141.425 | 170.828 | 184.053 | 109.494 | -0.335 | 0.099 |
| Tb927.10.12080 | 34.729 | 3.836 | 1.664 | 2.256 | 9.931 | 2.330 | -0.335 | 0.024 |
| Tb927.8.6570 | 253.024 | 360.562 | 33.277 | 474.127 | 471.388 | 419.340 | -0.335 | 0.067 |
| Tb927.4.1740 | 71.938 | 84.387 | 131.442 | 130.538 | 86.068 | 103.171 | -0.337 | 0.092 |
| Tb927.10.14730 | 141.396 | 95.894 | 54.906 | 119.579 | 137.378 | 106.499 | -0.337 | 0.087 |
| Tb927.9.3540 | 84.341 | 103.566 | 149.745 | 102.819 | 151.943 | 137.783 | -0.337 | 0.096 |

| | | | | | | | | |
|---|---|---|---|---|---|---|---|---|
| Tb927.10.6570 | 62.016 | 99.730 | 73.208 | 147.299 | 99.640 | 131.793 | -0.340 | 0.104 |
| Tb927.3.5370 | 339.845 | 372.069 | 517.451 | 490.888 | 500.849 | 421.670 | -0.341 | 0.139 |
| Tb927.8.1990 | 94.264 | 80.551 | 174.702 | 109.910 | 77.130 | 119.146 | -0.341 | 0.092 |
| Tb927.10.5280 | 176.124 | 130.416 | 94.838 | 172.762 | 146.647 | 177.387 | -0.345 | 0.108 |
| Tb927.5.1750 | 168.682 | 49.865 | 13.311 | 40.934 | 70.510 | 78.543 | -0.345 | 0.050 |
| Tb927.3.3230 | 2.481 | 34.522 | 163.055 | 26.752 | 70.841 | 33.947 | -0.345 | 0.039 |
| Tb927.10.6200 | 29.767 | 88.223 | 169.711 | 117.645 | 88.385 | 130.128 | -0.345 | 0.066 |
| Tb927.10.550 | 52.093 | 15.343 | 46.587 | 19.339 | 25.489 | 13.645 | -0.345 | 0.058 |
| Tb927.8.1945 | 173.644 | 26.850 | 271.204 | 35.777 | 47.006 | 19.636 | -0.347 | 0.074 |
| Tb927.10.12750 | 1423.878 | 560.021 | 633.919 | 694.592 | 786.198 | 657.631 | -0.348 | 0.119 |
| Tb927.11.290 | 99.225 | 115.073 | 163.055 | 154.712 | 127.447 | 158.084 | -0.351 | 0.111 |
| Tb927.10.15720 | 14.884 | 103.566 | 149.745 | 158.257 | 120.495 | 118.147 | -0.353 | 0.061 |
| Tb927.3.3390 | 34.729 | 65.208 | 48.251 | 76.389 | 88.716 | 84.866 | -0.354 | 0.096 |
| Tb927.11.14810 | 592.869 | 395.083 | 174.702 | 442.863 | 542.559 | 529.167 | -0.354 | 0.094 |
| Tb927.7.3800 | 4.961 | 23.015 | 1.664 | 34.488 | 25.820 | 27.956 | -0.354 | 0.055 |
| Tb927.11.11790 | 166.202 | 134.252 | 109.813 | 134.406 | 202.922 | 177.720 | -0.355 | 0.114 |
| Tb927.6.3580 | 245.582 | 245.489 | 247.911 | 346.490 | 245.294 | 350.448 | -0.355 | 0.142 |
| Tb927.11.7830 | 62.016 | 249.324 | 138.098 | 274.291 | 361.155 | 322.825 | -0.357 | 0.112 |
| Tb927.11.10720 | 39.690 | 57.536 | 61.562 | 54.794 | 77.130 | 89.526 | -0.359 | 0.089 |
| Tb927.1.1730 | 7.442 | 23.015 | 1.664 | 43.513 | 36.082 | 8.986 | -0.360 | 0.045 |
| Tb927.1.1700 | 166.202 | 172.609 | 18.302 | 191.778 | 222.453 | 250.938 | -0.361 | 0.067 |
| Tb927.1.2320 | 37.209 | 130.416 | 94.838 | 202.415 | 187.363 | 113.488 | -0.363 | 0.092 |
| Tb927.8.6038 | 548.218 | 126.580 | 1.664 | 81.868 | 185.046 | 221.984 | -0.365 | 0.040 |
| Tb927.10.6320 | 52.093 | 61.372 | 61.562 | 69.943 | 88.716 | 78.543 | -0.365 | 0.103 |
| Tb927.4.2750 | 128.992 | 172.609 | 151.408 | 281.060 | 168.164 | 217.990 | -0.366 | 0.126 |
| Tb927.10.11100 | 2.481 | 11.507 | 53.243 | 9.669 | 20.524 | 14.311 | -0.366 | 0.039 |
| Tb927.8.5740 | 32.248 | 49.865 | 63.225 | 44.157 | 86.399 | 62.568 | -0.368 | 0.082 |
| Tb927.10.5770 | 339.845 | 306.861 | 299.489 | 461.879 | 382.672 | 347.120 | -0.372 | 0.160 |
| Tb927.10.8840 | 265.427 | 333.711 | 562.374 | 415.788 | 494.891 | 388.389 | -0.376 | 0.128 |
| Tb927.10.13670 | 27.287 | 157.266 | 121.460 | 276.547 | 165.184 | 171.730 | -0.379 | 0.085 |
| Tb927.10.2590 | 27.287 | 84.387 | 33.277 | 78.323 | 150.288 | 101.507 | -0.383 | 0.100 |
| Tb927.9.14080 | 515.970 | 625.229 | 1058.195 | 662.683 | 978.527 | 804.733 | -0.383 | 0.135 |
| Tb927.8.8040 | 761.552 | 318.368 | 193.004 | 420.945 | 422.064 | 404.696 | -0.386 | 0.099 |
| Tb927.6.5140 | 89.302 | 199.460 | 53.243 | 328.440 | 226.425 | 227.642 | -0.387 | 0.129 |
| Tb927.5.1200 | 79.380 | 256.996 | 174.702 | 338.432 | 318.452 | 352.778 | -0.389 | 0.130 |
| Tb927.8.7030 | 49.612 | 126.580 | 8.319 | 101.530 | 215.501 | 181.048 | -0.391 | 0.078 |
| Tb927.8.6680 | 9.922 | 11.507 | 36.604 | 4.512 | 23.172 | 17.639 | -0.393 | 0.045 |
| Tb927.3.5210 | 62.016 | 46.029 | 206.315 | 37.389 | 86.068 | 57.909 | -0.393 | 0.079 |
| Tb927.4.1870 | 37.209 | 145.759 | 139.762 | 205.638 | 157.571 | 211.667 | -0.395 | 0.094 |
| Tb927.7.5040 | 104.186 | 184.117 | 231.272 | 255.597 | 221.129 | 249.940 | -0.396 | 0.126 |
| Tb927.9.4900 | 1113.800 | 866.882 | 890.148 | 1044.627 | 1223.821 | 1157.844 | -0.398 | 0.201 |
| Tb927.10.10170 | 220.776 | 115.073 | 93.174 | 147.299 | 141.350 | 167.736 | -0.403 | 0.116 |
| Tb927.4.2550 | 320.000 | 280.011 | 262.885 | 418.689 | 322.093 | 370.750 | -0.404 | 0.175 |
| Tb927.3.620 | 171.163 | 218.638 | 227.945 | 237.547 | 332.355 | 298.863 | -0.405 | 0.157 |
| Tb927.11.2540 | 64.496 | 134.252 | 13.311 | 151.489 | 194.977 | 187.039 | -0.406 | 0.092 |
| Tb927.6.1920 | 391.939 | 349.054 | 146.417 | 490.566 | 446.560 | 453.952 | -0.410 | 0.129 |
| Tb927.9.9000 | 287.752 | 383.576 | 382.681 | 530.210 | 513.098 | 486.567 | -0.411 | 0.190 |
| Tb927.5.2010 | 8429.160 | 2155.698 | 6778.439 | 2390.621 | 3052.103 | 3160.691 | -0.412 | 0.207 |
| Tb927.2.2270 | 138.915 | 92.058 | 133.106 | 57.050 | 190.343 | 120.477 | -0.414 | 0.099 |
| Tb927.11.6870 | 153.799 | 118.909 | 98.166 | 131.505 | 219.804 | 124.138 | -0.414 | 0.123 |
| Tb927.11.14850 | 1374.266 | 1089.356 | 1668.820 | 1539.061 | 1278.441 | 1541.906 | -0.416 | 0.215 |
| Tb927.11.15090 | 270.388 | 364.397 | 186.349 | 461.235 | 481.319 | 515.855 | -0.416 | 0.181 |
| Tb927.11.2660 | 404.342 | 479.470 | 405.974 | 635.930 | 691.523 | 591.735 | -0.416 | 0.211 |
| Tb927.3.3400 | 27.287 | 65.208 | 54.906 | 78.001 | 95.999 | 87.862 | -0.421 | 0.110 |
| Tb927.9.7070 | 64.496 | 164.938 | 445.906 | 252.696 | 251.252 | 158.417 | -0.421 | 0.086 |
| Tb927.2.5130 | 4.961 | 15.343 | 29.949 | 42.868 | 15.889 | 2.995 | -0.424 | 0.044 |
| Tb927.7.4230 | 14.884 | 122.744 | 89.847 | 198.225 | 135.061 | 161.080 | -0.425 | 0.089 |
| Tb927.6.3620 | 66.977 | 92.058 | 61.562 | 40.290 | 211.529 | 119.146 | -0.426 | 0.087 |
| Tb927.11.2360 | 74.419 | 176.445 | 440.915 | 217.564 | 229.073 | 265.582 | -0.428 | 0.092 |
| Tb927.5.3450 | 39.690 | 161.102 | 138.098 | 204.349 | 234.039 | 212.332 | -0.429 | 0.112 |
| Tb927.11.2310 | 2480.624 | 487.142 | 7307.536 | 593.062 | 724.626 | 651.974 | -0.431 | 0.135 |
| Tb927.11.11290 | 193.489 | 53.701 | 143.089 | 49.959 | 82.758 | 84.534 | -0.431 | 0.121 |
| Tb927.11.12190 | 32.248 | 53.701 | 133.106 | 104.431 | 58.923 | 53.915 | -0.432 | 0.085 |
| Tb927.4.3070 | 9.922 | 23.015 | 14.974 | 47.381 | 25.820 | 19.969 | -0.433 | 0.071 |
| Tb927.5.510 | 2.481 | 19.179 | 3.328 | 39.967 | 27.145 | 10.650 | -0.435 | 0.058 |
| Tb927.10.1040 | 27.287 | 42.193 | 3.328 | 43.513 | 50.979 | 76.879 | -0.437 | 0.071 |
| Tb927.11.950 | 86.822 | 126.580 | 256.230 | 156.323 | 184.053 | 174.392 | -0.439 | 0.120 |
| Tb927.11.640 | 305.117 | 487.142 | 337.757 | 490.888 | 725.950 | 764.796 | -0.439 | 0.188 |
| Tb927.9.1420 | 24.806 | 23.015 | 128.115 | 60.918 | 16.221 | 16.640 | -0.442 | 0.062 |
| Tb927.10.12030 | 94.264 | 61.372 | 264.549 | 78.968 | 78.785 | 92.521 | -0.443 | 0.111 |
| Tb927.6.2440 | 7.442 | 57.536 | 98.166 | 90.249 | 66.537 | 77.877 | -0.443 | 0.071 |
| Tb927.9.6320 | 121.551 | 122.744 | 144.753 | 171.795 | 200.605 | 129.463 | -0.447 | 0.155 |
| Tb927.8.2850 | 183.566 | 153.430 | 166.383 | 250.762 | 195.308 | 182.047 | -0.449 | 0.175 |
| Tb927.9.6660 | 32.248 | 99.730 | 229.608 | 127.637 | 121.157 | 160.081 | -0.451 | 0.089 |
| Tb927.10.7840 | 310.078 | 65.208 | 18.302 | 100.885 | 81.103 | 85.865 | -0.453 | 0.071 |
| Tb927.3.4340 | 54.574 | 49.865 | 181.357 | 58.339 | 77.130 | 69.557 | -0.455 | 0.101 |
| Tb927.7.2290 | 12.403 | 30.686 | 11.647 | 61.885 | 39.393 | 24.961 | -0.456 | 0.085 |
| Tb927.11.12570 | 106.667 | 122.744 | 64.889 | 225.944 | 135.723 | 143.774 | -0.457 | 0.142 |
| Tb927.9.9115 | 235.659 | 199.460 | 505.804 | 294.920 | 218.149 | 308.514 | -0.457 | 0.153 |
| Tb927.5.3980 | 275.349 | 291.518 | 665.532 | 328.118 | 438.616 | 434.316 | -0.458 | 0.151 |
| Tb927.6.4440 | 54.574 | 95.894 | 284.515 | 155.679 | 162.867 | 76.546 | -0.458 | 0.092 |

| | | | | | | | | |
|---|---|---|---|---|---|---|---|---|
| Tb927.1.3310 | 577.985 | 682.766 | 179.694 | 940.197 | 937.479 | 942.184 | -0.461 | 0.142 |
| Tb927.7.450 | 126.512 | 161.102 | 43.260 | 201.448 | 235.363 | 229.306 | -0.463 | 0.132 |
| Tb927.8.6270 | 2.481 | 11.507 | 54.906 | 18.050 | 9.600 | 19.969 | -0.464 | 0.050 |
| Tb927.7.4410 | 7.442 | 72.879 | 26.621 | 123.770 | 87.392 | 90.857 | -0.466 | 0.109 |
| Tb927.6.560 | 2.481 | 26.850 | 154.736 | 19.017 | 44.027 | 48.257 | -0.466 | 0.054 |
| Tb927.5.3920 | 952.560 | 383.576 | 898.468 | 697.170 | 495.884 | 399.039 | -0.468 | 0.194 |
| Tb927.5.4030 | 99.225 | 46.029 | 188.013 | 78.001 | 62.896 | 50.254 | -0.469 | 0.123 |
| Tb927.11.270 | 208.372 | 222.474 | 262.885 | 212.084 | 329.376 | 383.396 | -0.471 | 0.172 |
| Tb927.3.4790 | 317.520 | 249.324 | 176.366 | 348.424 | 317.458 | 371.415 | -0.472 | 0.181 |
| Tb927.10.9720 | 205.892 | 180.281 | 171.374 | 324.895 | 219.473 | 205.676 | -0.472 | 0.176 |
| Tb927.9.2550 | 119.070 | 180.281 | 281.187 | 218.208 | 291.969 | 239.956 | -0.472 | 0.151 |
| Tb927.10.5050 | 528.373 | 241.653 | 126.451 | 381.945 | 281.707 | 344.458 | -0.476 | 0.122 |
| Tb927.11.7800 | 54.574 | 107.401 | 16.638 | 171.150 | 110.233 | 166.738 | -0.476 | 0.119 |
| Tb927.6.2060 | 138.915 | 138.087 | 4.991 | 181.142 | 159.557 | 235.629 | -0.476 | 0.073 |
| Tb927.7.7270 | 329.923 | 276.175 | 286.179 | 313.614 | 378.037 | 465.933 | -0.482 | 0.209 |
| Tb927.9.2881 | 4.961 | 3.836 | 3.328 | 2.579 | 7.283 | 6.323 | -0.492 | 0.041 |
| Tb927.8.7870 | 79.380 | 88.223 | 158.064 | 110.555 | 127.447 | 135.453 | -0.497 | 0.155 |
| Tb927.2.2910 | 300.155 | 168.773 | 78.200 | 304.267 | 208.218 | 202.015 | -0.497 | 0.126 |
| Tb927.3.5200 | 324.962 | 138.087 | 1182.982 | 162.447 | 256.880 | 165.739 | -0.498 | 0.130 |
| Tb927.11.6460 | 57.054 | 76.715 | 139.762 | 141.497 | 91.033 | 92.521 | -0.498 | 0.130 |
| Tb927.8.1305 | 163.721 | 122.744 | 76.536 | 173.729 | 216.494 | 131.460 | -0.503 | 0.152 |
| Tb927.9.3010 | 81.861 | 53.701 | 103.157 | 106.042 | 41.379 | 80.873 | -0.503 | 0.124 |
| Tb927.10.12940 | 89.302 | 57.536 | 39.932 | 116.356 | 58.592 | 69.890 | -0.504 | 0.120 |
| Tb927.1.4220 | 297.675 | 295.354 | 584.004 | 477.995 | 475.029 | 304.521 | -0.505 | 0.177 |
| Tb927.7.4760 | 324.962 | 241.653 | 232.936 | 379.044 | 382.009 | 268.910 | -0.507 | 0.208 |
| Tb927.7.5640 | 124.031 | 92.058 | 217.962 | 117.001 | 114.537 | 161.413 | -0.509 | 0.162 |
| Tb927.8.7940 | 81.861 | 88.223 | 154.736 | 110.877 | 125.792 | 140.113 | -0.510 | 0.159 |
| Tb927.4.3760 | 401.861 | 241.653 | 479.183 | 374.209 | 337.320 | 322.492 | -0.512 | 0.258 |
| Tb927.11.14060 | 71.938 | 207.131 | 194.668 | 345.846 | 272.438 | 268.244 | -0.513 | 0.156 |
| Tb927.6.3890 | 111.628 | 99.730 | 36.604 | 154.712 | 133.074 | 139.114 | -0.513 | 0.138 |
| Tb927.8.2400 | 143.876 | 138.087 | 249.574 | 236.580 | 173.129 | 183.378 | -0.518 | 0.183 |
| Tb927.10.6460 | 79.380 | 222.474 | 156.400 | 376.143 | 280.052 | 299.528 | -0.518 | 0.185 |
| Tb927.9.4200 | 106.667 | 130.416 | 126.451 | 169.538 | 170.481 | 220.653 | -0.519 | 0.201 |
| Tb927.11.13840 | 414.264 | 513.992 | 923.425 | 699.104 | 689.537 | 821.706 | -0.519 | 0.192 |
| Tb927.10.3680 | 19.845 | 23.015 | 21.630 | 35.132 | 47.668 | 16.308 | -0.522 | 0.091 |
| Tb927.10.6920 | 133.954 | 122.744 | 201.323 | 180.820 | 158.895 | 189.036 | -0.522 | 0.197 |
| Tb927.10.15310 | 37.209 | 65.208 | 19.966 | 85.414 | 79.116 | 116.483 | -0.523 | 0.142 |
| Tb927.7.3610 | 49.612 | 95.894 | 141.425 | 125.703 | 127.447 | 161.413 | -0.527 | 0.145 |
| Tb927.10.1330 | 29.767 | 7.672 | 33.277 | 13.215 | 3.641 | 16.308 | -0.527 | 0.065 |
| Tb927.10.14910 | 2287.135 | 560.021 | 2911.701 | 716.187 | 837.839 | 872.626 | -0.530 | 0.298 |
| Tb927.11.10800 | 225.737 | 115.073 | 196.332 | 199.514 | 160.881 | 139.114 | -0.533 | 0.207 |
| Tb927.11.15740 | 59.535 | 180.281 | 181.357 | 224.010 | 279.390 | 279.227 | -0.533 | 0.155 |
| Tb927.4.3880 | 143.876 | 191.788 | 48.251 | 338.110 | 231.722 | 262.919 | -0.533 | 0.155 |
| Tb927.10.4680 | 838.451 | 103.566 | 94.838 | 178.886 | 142.674 | 128.797 | -0.536 | 0.106 |
| Tb927.10.7190 | 4.961 | 53.701 | 51.579 | 35.777 | 96.330 | 101.840 | -0.538 | 0.087 |
| Tb927.6.3140 | 37.209 | 34.522 | 26.621 | 28.364 | 68.854 | 53.250 | -0.539 | 0.113 |
| Tb927.10.10910 | 14.884 | 15.343 | 14.974 | 27.075 | 18.207 | 21.633 | -0.540 | 0.091 |
| Tb927.11.4740 | 119.070 | 195.624 | 161.391 | 302.655 | 235.694 | 315.171 | -0.540 | 0.227 |
| Tb927.11.3660 | 14.884 | 15.343 | 34.940 | 11.603 | 28.800 | 26.625 | -0.542 | 0.084 |
| Tb927.2.4090 | 158.760 | 95.894 | 21.630 | 144.398 | 130.095 | 144.439 | -0.542 | 0.109 |
| Tb927.4.1400 | 136.434 | 88.223 | 113.140 | 126.348 | 137.709 | 121.808 | -0.544 | 0.205 |
| Tb927.9.9190 | 486.202 | 168.773 | 124.787 | 220.142 | 267.473 | 252.935 | -0.549 | 0.148 |
| Tb927.10.10940 | 17.364 | 15.343 | 13.311 | 23.207 | 23.834 | 20.301 | -0.549 | 0.093 |
| Tb927.10.7590 | 731.784 | 46.029 | 297.825 | 101.207 | 42.372 | 58.574 | -0.550 | 0.137 |
| Tb927.3.1130 | 32.248 | 23.015 | 1.664 | 15.471 | 45.682 | 39.937 | -0.550 | 0.069 |
| Tb927.9.2865 | 4.961 | 3.836 | 4.991 | 2.256 | 7.945 | 6.656 | -0.550 | 0.047 |
| Tb927.8.7900 | 121.551 | 88.223 | 156.400 | 128.927 | 134.398 | 124.804 | -0.552 | 0.209 |
| Tb927.8.7930 | 96.744 | 84.387 | 134.770 | 113.778 | 128.109 | 129.796 | -0.554 | 0.198 |
| Tb927.11.3790 | 1014.575 | 398.919 | 321.119 | 739.394 | 445.567 | 573.763 | -0.555 | 0.164 |
| Tb927.8.1600 | 243.101 | 157.266 | 237.928 | 211.762 | 217.818 | 267.246 | -0.563 | 0.260 |
| Tb927.4.4770 | 74.419 | 122.744 | 196.332 | 166.315 | 210.867 | 166.738 | -0.563 | 0.167 |
| Tb927.11.2960 | 17.364 | 69.044 | 69.881 | 106.687 | 88.385 | 111.491 | -0.566 | 0.132 |
| Tb927.8.2120 | 14.884 | 34.522 | 1.664 | 28.686 | 18.538 | 106.166 | -0.567 | 0.077 |
| Tb927.11.15800 | 781.397 | 809.346 | 1557.344 | 1299.257 | 1181.118 | 1117.241 | -0.567 | 0.247 |
| Tb927.10.11970 | 463.877 | 168.773 | 312.800 | 319.738 | 262.838 | 168.734 | -0.569 | 0.205 |
| Tb927.10.14920 | 10505.442 | 3037.923 | 3192.888 | 4575.281 | 4636.416 | 4312.212 | -0.569 | 0.185 |
| Tb927.5.4250 | 9.922 | 3.836 | 6.655 | 5.157 | 6.952 | 4.992 | -0.571 | 0.054 |
| Tb927.3.1840 | 148.837 | 180.281 | 212.970 | 288.796 | 201.929 | 313.506 | -0.572 | 0.224 |
| Tb927.10.880 | 62.016 | 23.015 | 3.328 | 29.653 | 26.482 | 46.593 | -0.573 | 0.077 |
| Tb927.8.990 | 22.326 | 272.339 | 81.528 | 320.060 | 408.823 | 486.900 | -0.573 | 0.166 |
| Tb927.2.4210 | 523.412 | 329.875 | 171.374 | 485.409 | 417.430 | 570.435 | -0.574 | 0.178 |
| Tb927.9.7200 | 315.039 | 329.875 | 327.774 | 549.549 | 451.526 | 472.589 | -0.574 | 0.314 |
| Tb927.5.2620 | 27.287 | 46.029 | 8467.225 | 69.620 | 58.592 | 77.545 | -0.575 | 0.069 |
| Tb927.9.2861 | 577.985 | 180.281 | 359.387 | 278.804 | 256.218 | 273.902 | -0.581 | 0.260 |
| Tb927.3.2150 | 176.124 | 245.489 | 374.361 | 406.763 | 265.487 | 430.655 | -0.583 | 0.199 |
| Tb927.11.4520 | 109.147 | 141.923 | 76.536 | 166.638 | 225.101 | 245.946 | -0.583 | 0.221 |
| Tb927.5.320 | 17.364 | 11.507 | 51.579 | 11.603 | 29.462 | 10.650 | -0.583 | 0.082 |
| Tb927.3.910 | 305.117 | 287.682 | 2906.709 | 480.251 | 389.954 | 424.332 | -0.585 | 0.124 |
| Tb927.7.1030 | 39.690 | 19.179 | 3.328 | 22.562 | 27.807 | 35.943 | -0.585 | 0.081 |
| Tb927.5.3560 | 86.822 | 134.252 | 264.549 | 285.250 | 127.116 | 192.031 | -0.586 | 0.153 |
| Tb927.11.14870 | 389.458 | 352.890 | 227.945 | 565.665 | 466.753 | 563.446 | -0.592 | 0.267 |

| | | | | | | | | |
|---|---|---|---|---|---|---|---|---|
| Tb927.10.12310 | 94.264 | 34.522 | 1.664 | 56.728 | 55.944 | 43.598 | -0.594 | 0.076 |
| Tb927.8.5730 | 153.799 | 145.759 | 64.889 | 246.250 | 200.936 | 212.998 | -0.594 | 0.193 |
| Tb927.8.820 | 280.310 | 57.536 | 33.277 | 71.554 | 108.578 | 80.540 | -0.595 | 0.111 |
| Tb927.3.1380 | 575.505 | 540.842 | 871.846 | 834.800 | 824.929 | 796.080 | -0.598 | 0.320 |
| Tb927.7.4860 | 79.380 | 76.715 | 28.285 | 108.298 | 156.909 | 84.866 | -0.605 | 0.155 |
| Tb927.7.1172 | 12.403 | 23.015 | 19.966 | 52.860 | 17.876 | 34.279 | -0.605 | 0.106 |
| Tb927.9.4350 | 213.334 | 241.653 | 173.038 | 402.573 | 361.486 | 342.461 | -0.610 | 0.313 |
| Tb927.8.610 | 238.140 | 272.339 | 133.106 | 372.275 | 484.298 | 392.715 | -0.613 | 0.260 |
| Tb927.2.4330 | 297.675 | 222.474 | 412.630 | 243.027 | 401.871 | 376.407 | -0.614 | 0.259 |
| Tb927.9.13030 | 195.969 | 84.387 | 139.762 | 124.092 | 133.074 | 131.460 | -0.618 | 0.245 |
| Tb927.6.2780 | 27.287 | 95.894 | 139.762 | 134.728 | 173.791 | 134.455 | -0.623 | 0.146 |
| Tb927.8.4010 | 66.977 | 92.058 | 128.115 | 138.918 | 136.385 | 150.763 | -0.625 | 0.212 |
| Tb927.10.7675 | 1694.266 | 1894.866 | 6989.745 | 3384.322 | 2709.486 | 2688.767 | -0.628 | 0.185 |
| Tb927.9.2885 | 635.040 | 172.609 | 387.672 | 276.870 | 260.190 | 263.585 | -0.629 | 0.289 |
| Tb927.10.3880 | 528.373 | 249.324 | 1029.910 | 394.515 | 366.451 | 396.376 | -0.630 | 0.271 |
| Tb927.9.12140 | 2.481 | 34.522 | 1.664 | 35.132 | 57.930 | 67.560 | -0.633 | 0.129 |
| Tb927.2.1895 | 59.535 | 65.208 | 106.485 | 68.331 | 73.489 | 163.409 | -0.642 | 0.160 |
| Tb927.11.15030 | 225.737 | 130.416 | 44.923 | 228.200 | 214.508 | 167.736 | -0.642 | 0.155 |
| Tb927.5.1620 | 101.706 | 164.938 | 159.728 | 252.051 | 278.728 | 242.618 | -0.644 | 0.283 |
| Tb927.11.155 | 339.845 | 272.339 | 632.255 | 440.607 | 408.823 | 427.660 | -0.644 | 0.290 |
| Tb927.10.14260 | 19.845 | 11.507 | 26.621 | 3.868 | 16.552 | 33.614 | -0.646 | 0.083 |
| Tb927.9.13820 | 47.132 | 30.686 | 51.579 | 73.166 | 47.337 | 23.962 | -0.650 | 0.139 |
| Tb927.8.6460 | 131.473 | 7.672 | 68.217 | 1.289 | 17.214 | 17.639 | -0.651 | 0.080 |
| Tb927.9.13920 | 42.171 | 30.686 | 59.898 | 69.943 | 45.682 | 28.954 | -0.651 | 0.147 |
| Tb927.8.3800 | 111.628 | 23.015 | 19.966 | 33.521 | 42.041 | 32.948 | -0.652 | 0.115 |
| Tb927.9.9970 | 14.884 | 76.715 | 13.311 | 110.232 | 73.489 | 178.053 | -0.653 | 0.174 |
| Tb927.5.1010 | 37.209 | 42.193 | 61.562 | 41.579 | 75.144 | 83.202 | -0.659 | 0.163 |
| Tb927.2.5270 | 42.171 | 7.672 | 59.898 | 12.570 | 16.221 | 7.655 | -0.663 | 0.100 |
| Tb927.11.7370 | 99.225 | 99.730 | 54.906 | 159.224 | 178.426 | 136.452 | -0.664 | 0.237 |
| Tb927.8.6170 | 307.597 | 249.324 | 547.400 | 375.499 | 398.230 | 412.018 | -0.665 | 0.307 |
| Tb927.3.4160 | 143.876 | 103.566 | 216.298 | 156.323 | 190.012 | 146.436 | -0.665 | 0.269 |
| Tb927.3.3060 | 42.171 | 69.044 | 86.519 | 106.042 | 96.330 | 127.133 | -0.670 | 0.203 |
| Tb927.10.11750 | 277.830 | 429.605 | 517.451 | 656.881 | 665.703 | 728.853 | -0.671 | 0.316 |
| Tb927.7.730 | 163.721 | 84.387 | 56.570 | 169.861 | 113.875 | 119.479 | -0.672 | 0.185 |
| Tb927.4.3870 | 158.760 | 176.445 | 48.251 | 340.044 | 235.694 | 267.579 | -0.672 | 0.197 |
| Tb927.10.14450 | 119.070 | 145.759 | 33.277 | 266.233 | 228.080 | 203.014 | -0.673 | 0.190 |
| Tb927.5.2060 | 659.846 | 149.595 | 149.745 | 181.786 | 266.149 | 267.912 | -0.674 | 0.175 |
| Tb927.7.820 | 166.202 | 203.295 | 254.566 | 260.754 | 395.582 | 317.500 | -0.675 | 0.295 |
| Tb927.9.9320 | 141.396 | 134.252 | 226.281 | 197.902 | 241.983 | 204.012 | -0.677 | 0.290 |
| Tb927.10.6820 | 238.140 | 141.923 | 242.919 | 223.043 | 199.943 | 258.260 | -0.678 | 0.335 |
| Tb927.6.410 | 111.628 | 107.401 | 79.864 | 178.241 | 212.191 | 125.136 | -0.678 | 0.250 |
| Tb927.4.2265 | 57.054 | 65.208 | 11.647 | 91.216 | 120.826 | 101.840 | -0.682 | 0.155 |
| Tb927.10.11760 | 96.744 | 26.850 | 31.613 | 45.769 | 26.482 | 57.243 | -0.685 | 0.139 |
| Tb927.10.15470 | 205.892 | 157.266 | 201.323 | 291.052 | 257.873 | 210.336 | -0.686 | 0.334 |
| Tb927.1.870 | 238.140 | 149.595 | 430.932 | 194.679 | 233.377 | 294.536 | -0.687 | 0.272 |
| Tb927.2.5010 | 419.225 | 295.354 | 251.238 | 458.012 | 452.519 | 520.847 | -0.692 | 0.340 |
| Tb927.11.14110 | 69.457 | 103.566 | 123.123 | 127.637 | 159.226 | 215.328 | -0.693 | 0.237 |
| Tb927.8.6380 | 2.481 | 57.536 | 3.328 | 57.372 | 136.716 | 85.199 | -0.694 | 0.165 |
| Tb927.5.950 | 22.326 | 26.850 | 1.664 | 32.232 | 47.006 | 51.253 | -0.696 | 0.108 |
| Tb927.9.13520 | 260.466 | 126.580 | 76.536 | 207.572 | 177.763 | 229.971 | -0.696 | 0.199 |
| Tb927.7.7140 | 138.915 | 283.846 | 738.740 | 522.153 | 490.919 | 369.418 | -0.699 | 0.181 |
| Tb927.10.9830 | 9.922 | 26.850 | 164.719 | 64.463 | 28.138 | 38.273 | -0.700 | 0.104 |
| Tb927.5.3480 | 215.814 | 134.252 | 128.115 | 263.333 | 150.950 | 241.287 | -0.703 | 0.260 |
| Tb927.8.8010 | 64.496 | 84.387 | 19.966 | 149.877 | 130.757 | 131.460 | -0.703 | 0.194 |
| Tb927.11.11900 | 1867.910 | 782.495 | 1482.472 | 1195.149 | 1478.714 | 1149.191 | -0.704 | 0.441 |
| Tb927.5.4200 | 19.845 | 3.836 | 1.664 | 4.190 | 8.276 | 6.323 | -0.707 | 0.062 |
| Tb927.11.5580 | 156.279 | 122.744 | 204.651 | 191.134 | 218.811 | 191.365 | -0.707 | 0.333 |
| Tb927.9.2811 | 530.854 | 161.102 | 420.949 | 290.085 | 249.266 | 250.273 | -0.708 | 0.380 |
| Tb927.3.1860 | 1597.522 | 755.645 | 1246.208 | 1289.588 | 1234.083 | 1184.136 | -0.710 | 0.478 |
| Tb927.6.3420 | 399.380 | 253.160 | 1685.459 | 406.119 | 422.064 | 415.346 | -0.711 | 0.207 |
| Tb927.4.2290 | 287.752 | 249.324 | 349.404 | 451.565 | 397.237 | 376.740 | -0.712 | 0.407 |
| Tb927.7.460 | 528.373 | 483.306 | 946.719 | 849.304 | 826.584 | 701.229 | -0.713 | 0.356 |
| Tb927.11.3830 | 833.490 | 636.736 | 336.093 | 1087.496 | 949.727 | 1094.610 | -0.713 | 0.292 |
| Tb927.11.7475 | 161.241 | 180.281 | 146.417 | 362.606 | 275.749 | 248.941 | -0.714 | 0.345 |
| Tb927.3.1990 | 1478.452 | 1327.173 | 1968.310 | 2415.761 | 2127.865 | 2014.496 | -0.720 | 0.474 |
| Tb927.10.16180 | 52.093 | 138.087 | 136.434 | 202.737 | 239.335 | 240.954 | -0.721 | 0.247 |
| Tb927.8.4470 | 14.884 | 26.850 | 1.664 | 31.265 | 45.351 | 56.245 | -0.722 | 0.122 |
| Tb927.10.14620 | 32.248 | 7.672 | 29.949 | 6.124 | 13.572 | 18.305 | -0.723 | 0.101 |
| Tb927.10.3110 | 9.922 | 11.507 | 1.664 | 36.099 | 7.614 | 13.312 | -0.724 | 0.086 |
| Tb927.8.7090 | 627.598 | 115.073 | 222.953 | 226.588 | 169.157 | 175.391 | -0.726 | 0.236 |
| Tb927.10.8810 | 203.411 | 272.339 | 237.928 | 421.912 | 478.008 | 452.621 | -0.727 | 0.433 |
| Tb927.6.1810 | 2.481 | 15.343 | 64.889 | 4.190 | 36.082 | 35.943 | -0.727 | 0.081 |
| Tb927.9.15090 | 2.481 | 11.507 | 88.183 | 1.289 | 40.386 | 15.642 | -0.731 | 0.070 |
| Tb927.11.11080 | 496.125 | 168.773 | 193.004 | 283.961 | 276.411 | 281.557 | -0.734 | 0.269 |
| Tb927.11.5180 | 17.364 | 80.551 | 1.664 | 126.670 | 115.530 | 160.414 | -0.736 | 0.170 |
| Tb927.8.8280 | 34.729 | 30.686 | 1.664 | 58.339 | 71.172 | 23.962 | -0.737 | 0.105 |
| Tb927.10.610 | 84.341 | 19.179 | 68.217 | 8.703 | 42.703 | 44.596 | -0.738 | 0.130 |
| Tb927.11.12590 | 54.574 | 115.073 | 199.659 | 206.605 | 178.426 | 191.033 | -0.739 | 0.210 |
| Tb927.8.5820 | 17.364 | 84.387 | 94.838 | 164.381 | 158.233 | 100.176 | -0.740 | 0.169 |
| Tb927.4.5140 | 22.326 | 23.015 | 1.664 | 47.703 | 31.779 | 35.943 | -0.741 | 0.112 |
| Tb927.11.13320 | 54.574 | 153.430 | 166.383 | 260.754 | 257.211 | 251.604 | -0.742 | 0.245 |

| | | | | | | | | |
|---|---|---|---|---|---|---|---|---|
| Tb927.8.1280 | 233.179 | 337.547 | 183.021 | 672.674 | 477.015 | 544.476 | -0.742 | 0.407 |
| Tb927.11.11435 | 34.729 | 76.715 | 194.668 | 210.150 | 84.744 | 90.191 | -0.743 | 0.155 |
| Tb927.7.2070 | 57.054 | 88.223 | 196.332 | 145.365 | 165.184 | 132.458 | -0.743 | 0.207 |
| Tb927.11.14040 | 7.442 | 230.146 | 31.613 | 396.449 | 375.058 | 386.392 | -0.746 | 0.263 |
| Tb927.6.4350 | 19.845 | 95.894 | 76.536 | 173.406 | 122.812 | 186.706 | -0.747 | 0.198 |
| Tb927.4.410 | 96.744 | 157.266 | 91.511 | 304.589 | 291.969 | 196.358 | -0.749 | 0.337 |
| Tb927.8.1000 | 52.093 | 42.193 | 3.328 | 81.224 | 33.765 | 97.846 | -0.750 | 0.117 |
| Tb927.9.2845 | 558.140 | 161.102 | 377.689 | 275.581 | 264.494 | 273.237 | -0.751 | 0.394 |
| Tb927.10.1340 | 322.481 | 372.069 | 509.132 | 537.946 | 661.068 | 680.928 | -0.752 | 0.401 |
| Tb927.10.5150 | 104.186 | 210.967 | 183.021 | 370.342 | 367.775 | 328.816 | -0.753 | 0.355 |
| Tb927.5.2660 | 96.744 | 15.343 | 1.664 | 14.827 | 19.531 | 43.265 | -0.754 | 0.087 |
| Tb927.9.2853 | 573.024 | 157.266 | 404.310 | 278.481 | 255.225 | 262.254 | -0.755 | 0.404 |
| Tb927.9.13340 | 104.186 | 84.387 | 196.332 | 104.431 | 150.950 | 172.062 | -0.756 | 0.260 |
| Tb927.9.13070 | 116.589 | 149.595 | 116.468 | 316.192 | 205.239 | 237.293 | -0.758 | 0.351 |
| Tb927.11.10120 | 138.915 | 99.730 | 23.294 | 173.084 | 181.736 | 151.761 | -0.760 | 0.178 |
| Tb927.11.460 | 840.931 | 391.248 | 540.744 | 725.534 | 616.710 | 646.649 | -0.761 | 0.428 |
| Tb927.2.6240 | 2.481 | 3.836 | 3.328 | 2.579 | 7.614 | 9.319 | -0.761 | 0.066 |
| Tb927.8.2420 | 76.899 | 115.073 | 236.264 | 244.960 | 195.639 | 146.103 | -0.765 | 0.227 |
| Tb927.9.14170 | 161.241 | 126.580 | 168.047 | 179.208 | 196.963 | 269.243 | -0.765 | 0.352 |
| Tb927.3.1120 | 434.109 | 260.832 | 163.055 | 438.673 | 430.671 | 460.608 | -0.765 | 0.293 |
| Tb927.9.2855 | 580.466 | 149.595 | 331.102 | 270.423 | 254.563 | 238.292 | -0.766 | 0.358 |
| Tb927.4.3980 | 692.094 | 306.861 | 404.310 | 623.038 | 436.961 | 505.870 | -0.766 | 0.371 |
| Tb927.4.4670 | 22.326 | 30.686 | 26.621 | 32.876 | 38.400 | 85.865 | -0.771 | 0.164 |
| Tb927.8.870 | 34.729 | 115.073 | 111.477 | 178.563 | 163.198 | 247.610 | -0.772 | 0.229 |
| Tb927.7.1510 | 99.225 | 88.223 | 58.234 | 234.646 | 78.454 | 139.447 | -0.774 | 0.212 |
| Tb927.11.16520 | 292.714 | 195.624 | 201.323 | 332.631 | 327.720 | 344.125 | -0.775 | 0.417 |
| Tb927.9.5000 | 451.474 | 214.803 | 164.719 | 301.366 | 354.203 | 450.624 | -0.780 | 0.275 |
| Tb927.8.7390 | 27.287 | 126.580 | 164.719 | 225.944 | 266.811 | 161.413 | -0.785 | 0.186 |
| Tb927.11.1440 | 109.147 | 15.343 | 148.081 | 64.463 | 2.979 | 11.981 | -0.787 | 0.106 |
| Tb927.5.2110 | 39.690 | 30.686 | 129.779 | 48.992 | 50.317 | 59.573 | -0.787 | 0.182 |
| Tb927.10.13430 | 647.443 | 122.744 | 1377.650 | 222.398 | 203.253 | 210.668 | -0.789 | 0.335 |
| Tb927.1.2880 | 2.481 | 7.672 | 23.294 | 13.215 | 11.586 | 14.976 | -0.789 | 0.092 |
| Tb927.9.13780 | 458.915 | 299.189 | 387.672 | 447.697 | 552.821 | 553.795 | -0.792 | 0.490 |
| Tb927.6.3000 | 176.124 | 141.923 | 197.996 | 131.183 | 267.473 | 338.800 | -0.792 | 0.281 |
| Tb927.11.3330 | 49.612 | 103.566 | 71.545 | 268.167 | 162.205 | 108.829 | -0.795 | 0.256 |
| Tb927.10.12370 | 186.047 | 237.817 | 452.561 | 438.673 | 389.623 | 410.354 | -0.796 | 0.324 |
| Tb927.9.7740 | 29.767 | 126.580 | 81.528 | 250.762 | 215.832 | 193.029 | -0.797 | 0.274 |
| Tb927.10.2020 | 64.496 | 164.938 | 158.064 | 281.382 | 270.783 | 308.847 | -0.799 | 0.308 |
| Tb927.5.4210 | 7.442 | 3.836 | 1.664 | 5.157 | 8.938 | 5.991 | -0.804 | 0.073 |
| Tb927.9.2815 | 4.961 | 3.836 | 1.664 | 4.190 | 7.945 | 7.987 | -0.806 | 0.073 |
| Tb927.10.2010 | 74.419 | 164.938 | 207.979 | 298.787 | 251.914 | 318.166 | -0.812 | 0.292 |
| Tb927.7.7130 | 471.319 | 191.788 | 384.344 | 358.094 | 321.431 | 330.813 | -0.812 | 0.493 |
| Tb927.11.10270 | 245.582 | 195.624 | 217.962 | 378.399 | 351.886 | 304.853 | -0.819 | 0.480 |
| Tb927.9.2875 | 570.543 | 157.266 | 405.974 | 291.374 | 274.755 | 269.243 | -0.824 | 0.462 |
| Tb927.3.4180 | 146.357 | 95.894 | 1.664 | 208.539 | 171.143 | 130.461 | -0.826 | 0.121 |
| Tb927.10.470 | 1612.406 | 590.707 | 875.174 | 1048.818 | 1052.016 | 1042.692 | -0.827 | 0.455 |
| Tb927.9.5380 | 2.481 | 3.836 | 98.166 | 3.868 | 13.903 | 2.662 | -0.828 | 0.074 |
| Tb927.9.10680 | 3073.493 | 130.416 | 96.502 | 244.316 | 250.590 | 200.351 | -0.829 | 0.145 |
| Tb927.7.2270 | 275.349 | 272.339 | 209.642 | 477.995 | 531.304 | 444.633 | -0.832 | 0.502 |
| Tb927.5.3830 | 138.915 | 107.401 | 88.183 | 192.423 | 249.266 | 131.793 | -0.832 | 0.313 |
| Tb927.11.1840 | 49.612 | 61.372 | 54.906 | 112.166 | 117.847 | 98.179 | -0.834 | 0.325 |
| Tb927.11.7660 | 168.682 | 111.237 | 183.021 | 196.291 | 208.549 | 190.034 | -0.834 | 0.444 |
| Tb927.9.1970 | 71.938 | 122.744 | 179.694 | 245.283 | 206.232 | 205.343 | -0.835 | 0.307 |
| Tb927.11.16040 | 491.164 | 241.653 | 277.859 | 532.789 | 381.016 | 383.396 | -0.839 | 0.401 |
| Tb927.10.9445 | 119.070 | 57.536 | 124.787 | 128.282 | 84.413 | 96.515 | -0.841 | 0.324 |
| Tb927.8.6700 | 44.651 | 3.836 | 58.234 | 9.992 | 3.641 | 6.989 | -0.842 | 0.103 |
| Tb927.11.2690 | 17.364 | 7.672 | 3.328 | 3.545 | 14.234 | 23.629 | -0.847 | 0.092 |
| Tb927.3.2475 | 4.961 | 19.179 | 3.328 | 1.934 | 46.344 | 55.246 | -0.847 | 0.100 |
| Tb927.5.4350 | 99.225 | 38.358 | 13.311 | 44.157 | 91.696 | 71.221 | -0.848 | 0.158 |
| Tb927.9.4930 | 69.457 | 134.252 | 434.259 | 210.795 | 270.783 | 243.284 | -0.848 | 0.211 |
| Tb927.10.3290 | 84.341 | 118.909 | 272.868 | 321.994 | 155.253 | 165.073 | -0.849 | 0.241 |
| Tb927.8.3560 | 312.559 | 176.445 | 204.651 | 321.994 | 306.865 | 324.489 | -0.849 | 0.457 |
| Tb927.5.4240 | 9.922 | 3.836 | 4.991 | 5.802 | 8.276 | 6.656 | -0.849 | 0.087 |
| Tb927.10.3770 | 119.070 | 145.759 | 201.323 | 283.316 | 253.901 | 251.937 | -0.852 | 0.409 |
| Tb927.9.7720 | 518.450 | 464.127 | 910.114 | 942.775 | 784.212 | 787.760 | -0.853 | 0.468 |
| Tb927.8.7890 | 116.589 | 72.879 | 136.434 | 119.579 | 143.667 | 131.793 | -0.853 | 0.383 |
| Tb927.10.9110 | 166.202 | 118.909 | 214.634 | 270.101 | 186.701 | 190.034 | -0.859 | 0.405 |
| Tb927.3.1070 | 297.675 | 214.803 | 490.830 | 349.069 | 459.802 | 361.098 | -0.860 | 0.440 |
| Tb927.7.5780 | 71.938 | 34.522 | 39.932 | 71.877 | 53.627 | 62.568 | -0.861 | 0.250 |
| Tb927.6.3800 | 71.938 | 26.850 | 79.864 | 44.480 | 56.275 | 45.928 | -0.865 | 0.260 |
| Tb927.10.7700 | 208.372 | 191.788 | 21.630 | 344.234 | 385.320 | 319.164 | -0.866 | 0.194 |
| Tb927.9.9580 | 245.582 | 107.401 | 8.319 | 205.638 | 196.632 | 185.375 | -0.867 | 0.150 |
| Tb927.4.1850 | 156.279 | 26.850 | 3.328 | 37.389 | 51.310 | 58.242 | -0.867 | 0.120 |
| Tb927.5.4170 | 7.442 | 3.836 | 6.655 | 4.512 | 9.269 | 7.322 | -0.875 | 0.089 |
| Tb927.6.1280 | 322.481 | 372.069 | 587.332 | 694.592 | 691.854 | 666.617 | -0.879 | 0.482 |
| Tb927.11.16830 | 19.845 | 46.029 | 114.804 | 115.389 | 85.737 | 52.917 | -0.880 | 0.183 |
| Tb927.10.6230 | 183.566 | 149.595 | 307.808 | 321.027 | 248.604 | 257.595 | -0.882 | 0.426 |
| Tb927.11.8990 | 4.961 | 53.701 | 8.319 | 145.687 | 42.703 | 108.829 | -0.884 | 0.205 |
| Tb927.6.2630 | 133.954 | 57.536 | 6.655 | 146.009 | 86.730 | 85.865 | -0.884 | 0.151 |
| Tb927.4.4220 | 136.434 | 53.701 | 104.821 | 105.075 | 92.689 | 99.843 | -0.885 | 0.363 |
| Tb927.7.2550 | 52.093 | 11.507 | 1.664 | 18.372 | 17.214 | 28.289 | -0.888 | 0.108 |

| | | | | | | | | |
|---|---|---|---|---|---|---|---|---|
| Tb927.11.11210 | 22.326 | 65.208 | 34.940 | 89.926 | 124.468 | 147.767 | -0.889 | 0.307 |
| Tb927.11.4700 | 143.876 | 76.715 | 8.319 | 100.240 | 184.053 | 142.442 | -0.891 | 0.160 |
| Tb927.11.8980 | 984.808 | 935.926 | 1031.574 | 1832.369 | 1769.359 | 1604.807 | -0.891 | 0.725 |
| Tb927.10.8610 | 491.164 | 46.029 | 346.076 | 116.356 | 84.744 | 56.245 | -0.898 | 0.321 |
| Tb927.11.12790 | 22.326 | 15.343 | 24.957 | 39.000 | 27.476 | 19.636 | -0.904 | 0.177 |
| Tb927.2.4240 | 141.396 | 53.701 | 4.991 | 122.803 | 59.254 | 119.479 | -0.904 | 0.145 |
| Tb927.11.12070 | 228.217 | 161.102 | 78.200 | 298.465 | 295.941 | 311.842 | -0.907 | 0.337 |
| Tb927.11.10320 | 248.062 | 111.237 | 46.587 | 232.390 | 154.260 | 239.290 | -0.907 | 0.236 |
| Tb927.8.4060 | 79.380 | 76.715 | 133.106 | 134.084 | 133.405 | 165.406 | -0.911 | 0.376 |
| Tb927.11.5870 | 44.651 | 46.029 | 43.260 | 92.182 | 79.116 | 88.860 | -0.914 | 0.333 |
| Tb927.11.2560 | 377.055 | 172.609 | 457.553 | 278.804 | 356.851 | 341.130 | -0.916 | 0.556 |
| Tb927.11.15130 | 79.380 | 53.701 | 103.157 | 161.803 | 49.986 | 92.188 | -0.916 | 0.255 |
| Tb927.4.4690 | 101.706 | 111.237 | 148.081 | 296.531 | 124.137 | 210.003 | -0.918 | 0.335 |
| Tb927.11.4160 | 382.016 | 268.503 | 607.298 | 500.557 | 511.442 | 512.859 | -0.921 | 0.552 |
| Tb927.6.1430 | 27.287 | 61.372 | 43.260 | 107.976 | 140.688 | 100.176 | -0.922 | 0.334 |
| Tb927.8.7570 | 19.845 | 23.015 | 23.294 | 65.108 | 33.765 | 31.950 | -0.922 | 0.202 |
| Tb927.1.740 | 176.124 | 272.339 | 450.898 | 452.855 | 628.627 | 467.930 | -0.923 | 0.380 |
| Tb927.7.5650 | 19.845 | 53.701 | 108.149 | 117.323 | 55.613 | 133.124 | -0.926 | 0.198 |
| Tb927.11.3950 | 508.528 | 387.412 | 758.706 | 639.476 | 867.632 | 703.226 | -0.927 | 0.562 |
| Tb927.7.760 | 2.481 | 57.536 | 121.460 | 89.926 | 112.550 | 126.135 | -0.929 | 0.148 |
| Tb927.2.2130 | 436.590 | 272.339 | 494.157 | 609.823 | 413.126 | 532.495 | -0.929 | 0.576 |
| Tb927.7.6450 | 570.543 | 525.499 | 813.612 | 881.858 | 1033.809 | 1087.621 | -0.930 | 0.622 |
| Tb927.5.2900 | 138.915 | 65.208 | 111.477 | 179.853 | 108.247 | 84.866 | -0.931 | 0.329 |
| Tb927.11.14480 | 7.442 | 95.894 | 116.468 | 150.199 | 175.115 | 225.978 | -0.938 | 0.185 |
| Tb927.3.2330 | 181.086 | 138.087 | 39.932 | 204.026 | 308.521 | 281.890 | -0.939 | 0.273 |
| Tb927.1.2230 | 57.054 | 53.701 | 64.889 | 95.406 | 145.985 | 68.559 | -0.944 | 0.310 |
| Tb927.11.16990 | 94.264 | 38.358 | 54.906 | 73.488 | 93.351 | 54.914 | -0.946 | 0.293 |
| Tb927.10.14840 | 19.845 | 3.836 | 6.655 | 13.215 | 4.303 | 4.659 | -0.947 | 0.095 |
| Tb927.1.4520 | 91.783 | 42.193 | 8.319 | 82.513 | 77.130 | 84.534 | -0.948 | 0.180 |
| Tb927.7.1310 | 270.388 | 95.894 | 199.659 | 163.737 | 186.039 | 206.675 | -0.952 | 0.490 |
| Tb927.6.3510 | 79.380 | 49.865 | 54.906 | 88.315 | 105.268 | 96.182 | -0.954 | 0.364 |
| Tb927.1.4800 | 158.760 | 126.580 | 124.787 | 204.026 | 248.273 | 285.218 | -0.958 | 0.500 |
| Tb927.4.3530 | 96.744 | 88.223 | 116.468 | 213.696 | 164.522 | 136.119 | -0.959 | 0.431 |
| Tb927.11.3940 | 396.900 | 153.430 | 151.408 | 296.853 | 251.583 | 348.119 | -0.962 | 0.378 |
| Tb927.7.1430 | 220.776 | 141.923 | 232.936 | 231.745 | 301.569 | 298.197 | -0.966 | 0.568 |
| Tb927.5.2810 | 2597.213 | 778.660 | 4934.916 | 1791.757 | 1448.259 | 1337.228 | -0.970 | 0.548 |
| Tb927.10.13320 | 4.961 | 61.372 | 74.872 | 129.571 | 92.689 | 139.447 | -0.974 | 0.188 |
| Tb927.8.5870 | 71.938 | 15.343 | 51.579 | 34.810 | 27.145 | 28.622 | -0.977 | 0.236 |
| Tb927.10.1740 | 374.574 | 103.566 | 136.434 | 154.067 | 184.384 | 275.899 | -0.984 | 0.338 |
| Tb927.10.4450 | 2768.376 | 30.686 | 64.889 | 55.761 | 78.785 | 47.592 | -0.984 | 0.156 |
| Tb927.11.12760 | 24.806 | 49.865 | 8.319 | 96.373 | 98.647 | 101.174 | -0.985 | 0.301 |
| Tb927.10.13420 | 14.884 | 107.401 | 490.830 | 307.168 | 152.605 | 179.051 | -0.987 | 0.168 |
| Tb927.11.6540 | 176.124 | 134.252 | 128.115 | 321.027 | 203.915 | 274.568 | -0.989 | 0.493 |
| Tb927.5.1280 | 332.404 | 168.773 | 206.315 | 292.341 | 413.457 | 300.527 | -0.991 | 0.510 |
| Tb927.10.7110 | 3651.478 | 318.368 | 572.357 | 586.294 | 551.497 | 764.463 | -0.994 | 0.285 |
| Tb927.10.9050 | 27.287 | 118.909 | 104.821 | 247.539 | 219.804 | 247.277 | -1.002 | 0.333 |
| Tb927.11.5150 | 1007.133 | 590.707 | 577.349 | 1133.264 | 1210.579 | 1209.762 | -1.004 | 0.633 |
| Tb927.10.910 | 66.977 | 164.938 | 297.825 | 402.573 | 247.280 | 346.455 | -1.010 | 0.310 |
| Tb927.3.4970 | 24.806 | 92.058 | 53.243 | 185.654 | 164.853 | 205.676 | -1.010 | 0.414 |
| Tb927.7.510 | 218.295 | 191.788 | 297.825 | 416.433 | 453.512 | 289.211 | -1.011 | 0.554 |
| Tb927.11.4170 | 945.118 | 521.664 | 1126.412 | 1178.389 | 992.761 | 987.778 | -1.013 | 0.799 |
| Tb927.8.5020 | 198.450 | 95.894 | 242.919 | 177.274 | 168.826 | 234.631 | -1.013 | 0.528 |
| Tb927.10.11050 | 203.411 | 115.073 | 124.787 | 278.804 | 227.087 | 193.362 | -1.018 | 0.490 |
| Tb927.2.4550 | 32.248 | 26.850 | 9.983 | 11.603 | 95.668 | 55.912 | -1.018 | 0.167 |
| Tb927.8.4110 | 64.496 | 69.044 | 133.106 | 144.398 | 128.109 | 148.100 | -1.022 | 0.405 |
| Tb927.9.4940 | 310.078 | 53.701 | 28.285 | 82.513 | 135.723 | 109.161 | -1.023 | 0.206 |
| Tb927.9.1520 | 66.977 | 99.730 | 435.923 | 175.985 | 243.308 | 189.701 | -1.025 | 0.267 |
| Tb927.8.2330 | 7.442 | 49.865 | 3.328 | 138.274 | 109.571 | 57.243 | -1.028 | 0.282 |
| Tb927.11.14280 | 54.574 | 138.087 | 19.966 | 286.862 | 325.072 | 233.632 | -1.029 | 0.414 |
| Tb927.3.790 | 37.209 | 65.208 | 86.519 | 177.274 | 150.619 | 72.220 | -1.032 | 0.308 |
| Tb927.11.3450 | 161.241 | 180.281 | 615.617 | 400.639 | 321.431 | 384.728 | -1.033 | 0.361 |
| Tb927.10.14780 | 52.093 | 7.672 | 3.328 | 34.488 | 2.979 | 9.651 | -1.034 | 0.109 |
| Tb927.2.2160 | 57.054 | 161.102 | 425.940 | 303.944 | 329.707 | 359.101 | -1.038 | 0.273 |
| Tb927.5.1070 | 131.473 | 34.522 | 41.596 | 45.447 | 104.275 | 63.234 | -1.040 | 0.259 |
| Tb927.3.4820 | 54.574 | 11.507 | 19.966 | 6.769 | 22.510 | 41.934 | -1.044 | 0.156 |
| Tb927.6.900 | 109.147 | 65.208 | 34.940 | 163.737 | 85.406 | 157.086 | -1.054 | 0.312 |
| Tb927.4.3610 | 4.961 | 7.672 | 3.328 | 21.595 | 18.538 | 7.655 | -1.054 | 0.141 |
| Tb927.8.4680 | 186.047 | 122.744 | 216.298 | 324.895 | 203.253 | 236.628 | -1.054 | 0.559 |
| Tb927.6.2480 | 161.241 | 103.566 | 49.915 | 144.720 | 248.273 | 253.601 | -1.057 | 0.346 |
| Tb927.7.490 | 138.915 | 46.029 | 387.672 | 133.117 | 90.371 | 63.899 | -1.057 | 0.320 |
| Tb927.7.3700 | 463.877 | 337.547 | 126.451 | 698.782 | 637.234 | 772.118 | -1.058 | 0.401 |
| Tb927.7.1200 | 223.256 | 111.237 | 124.787 | 186.621 | 291.638 | 216.992 | -1.059 | 0.481 |
| Tb927.11.10040 | 739.226 | 345.219 | 532.425 | 860.907 | 601.152 | 701.895 | -1.063 | 0.693 |
| Tb927.10.2860 | 99.225 | 38.358 | 153.072 | 76.711 | 75.144 | 88.860 | -1.065 | 0.410 |
| Tb927.6.1080 | 64.496 | 61.372 | 2098.088 | 165.348 | 107.916 | 112.490 | -1.067 | 0.188 |
| Tb927.9.13610 | 525.892 | 421.934 | 545.736 | 960.181 | 757.398 | 936.526 | -1.068 | 0.846 |
| Tb927.8.6720 | 29.767 | 3.836 | 46.587 | 13.860 | 3.972 | 6.323 | -1.070 | 0.130 |
| Tb927.2.6200 | 2.481 | 3.836 | 3.328 | 2.256 | 7.945 | 13.978 | -1.071 | 0.099 |
| Tb927.11.10880 | 44.651 | 149.595 | 271.204 | 356.804 | 306.865 | 280.891 | -1.074 | 0.308 |
| Tb927.6.4170 | 57.054 | 172.609 | 419.285 | 375.499 | 339.638 | 378.072 | -1.078 | 0.294 |
| Tb927.8.5140 | 176.124 | 103.566 | 271.204 | 204.349 | 264.825 | 190.034 | -1.085 | 0.556 |

| | | | | | | | | |
|---|---|---|---|---|---|---|---|---|
| Tb927.9.12730 | 535.815 | 23.015 | 6.655 | 39.323 | 55.613 | 51.585 | -1.086 | 0.155 |
| Tb927.4.4610 | 121.551 | 69.044 | 1.664 | 151.811 | 142.012 | 146.103 | -1.087 | 0.171 |
| Tb927.3.4750 | 305.117 | 161.102 | 229.608 | 334.242 | 337.651 | 356.106 | -1.089 | 0.714 |
| Tb927.9.15380 | 131.473 | 118.909 | 144.753 | 249.795 | 225.763 | 283.554 | -1.089 | 0.651 |
| Tb927.2.1380 | 114.109 | 53.701 | 133.106 | 148.266 | 111.226 | 83.868 | -1.092 | 0.447 |
| Tb927.10.1710 | 156.279 | 256.996 | 234.600 | 641.087 | 509.787 | 494.555 | -1.094 | 0.681 |
| Tb927.10.9900 | 1017.056 | 560.021 | 1026.582 | 1121.661 | 1203.297 | 1267.006 | -1.096 | 0.999 |
| Tb927.9.10250 | 1116.281 | 69.044 | 236.264 | 157.935 | 118.509 | 166.738 | -1.097 | 0.330 |
| Tb927.7.4050 | 52.093 | 164.938 | 239.591 | 385.168 | 326.065 | 348.119 | -1.098 | 0.362 |
| Tb927.9.11030 | 79.380 | 107.401 | 64.889 | 256.242 | 244.301 | 189.701 | -1.099 | 0.591 |
| Tb927.3.1180 | 71.938 | 69.044 | 78.200 | 191.134 | 121.157 | 133.789 | -1.107 | 0.493 |
| Tb927.9.12440 | 104.186 | 72.879 | 64.889 | 154.712 | 196.301 | 121.143 | -1.111 | 0.472 |
| Tb927.9.6720 | 245.582 | 92.058 | 16.638 | 92.827 | 277.073 | 226.643 | -1.111 | 0.213 |
| Tb927.10.5910 | 89.302 | 92.058 | 292.834 | 191.134 | 202.922 | 203.014 | -1.112 | 0.403 |
| Tb927.11.6760 | 362.171 | 299.189 | 111.477 | 803.212 | 581.290 | 561.782 | -1.117 | 0.447 |
| Tb927.1.4710 | 94.264 | 15.343 | 1.664 | 24.496 | 31.448 | 43.931 | -1.118 | 0.148 |
| Tb927.1.2200 | 111.628 | 107.401 | 119.796 | 217.886 | 232.715 | 248.609 | -1.118 | 0.672 |
| Tb927.5.890 | 59.535 | 19.179 | 34.940 | 24.818 | 57.268 | 42.932 | -1.119 | 0.266 |
| Tb927.5.4070 | 19.845 | 23.015 | 1.664 | 61.885 | 69.516 | 18.637 | -1.120 | 0.178 |
| Tb927.10.14090 | 37.209 | 15.343 | 18.302 | 36.422 | 27.476 | 36.276 | -1.122 | 0.251 |
| Tb927.11.4230 | 74.419 | 180.281 | 472.527 | 461.879 | 416.106 | 301.525 | -1.125 | 0.322 |
| Tb927.11.7550 | 24.806 | 30.686 | 71.545 | 72.521 | 77.792 | 50.587 | -1.126 | 0.306 |
| Tb927.11.4360 | 4.961 | 49.865 | 3.328 | 93.794 | 88.385 | 144.772 | -1.128 | 0.373 |
| Tb927.4.5790 | 2.481 | 15.343 | 3.328 | 17.727 | 45.682 | 37.275 | -1.129 | 0.201 |
| Tb927.7.1870 | 203.411 | 161.102 | 435.923 | 291.052 | 423.719 | 345.789 | -1.134 | 0.544 |
| Tb927.10.4770 | 1066.668 | 122.744 | 339.421 | 259.465 | 222.453 | 326.486 | -1.134 | 0.439 |
| Tb927.9.9150 | 138.915 | 69.044 | 9.983 | 116.356 | 184.053 | 154.756 | -1.136 | 0.235 |
| Tb927.7.4660 | 71.938 | 80.551 | 44.923 | 210.795 | 143.336 | 177.055 | -1.136 | 0.515 |
| Tb927.4.1680 | 193.489 | 103.566 | 28.285 | 187.910 | 224.770 | 271.905 | -1.140 | 0.306 |
| Tb927.8.5240 | 39.690 | 53.701 | 3.328 | 143.753 | 114.537 | 97.846 | -1.144 | 0.254 |
| Tb927.7.1700 | 52.093 | 61.372 | 68.217 | 109.265 | 185.708 | 115.485 | -1.157 | 0.469 |
| Tb927.10.5880 | 7.442 | 46.029 | 94.838 | 66.719 | 69.185 | 172.395 | -1.159 | 0.216 |
| Tb927.11.250 | 91.783 | 26.850 | 6.655 | 63.496 | 43.696 | 73.218 | -1.163 | 0.204 |
| Tb927.1.3320 | 96.744 | 176.445 | 509.132 | 373.887 | 382.340 | 430.655 | -1.165 | 0.375 |
| Tb927.9.13860 | 69.457 | 23.015 | 39.932 | 77.356 | 49.655 | 27.956 | -1.167 | 0.292 |
| Tb927.11.2880 | 24.806 | 53.701 | 291.170 | 167.927 | 63.227 | 131.127 | -1.169 | 0.237 |
| Tb927.8.4180 | 143.876 | 26.850 | 61.562 | 69.620 | 63.889 | 47.925 | -1.172 | 0.354 |
| Tb927.11.12340 | 168.682 | 30.686 | 3.328 | 77.678 | 62.565 | 67.228 | -1.172 | 0.178 |
| Tb927.11.280 | 136.434 | 103.566 | 76.536 | 274.291 | 217.818 | 209.004 | -1.174 | 0.584 |
| Tb927.4.3370 | 265.427 | 161.102 | 164.719 | 319.738 | 348.244 | 423.999 | -1.176 | 0.684 |
| Tb927.2.3295 | 7.442 | 3.836 | 21.630 | 18.372 | 5.296 | 2.330 | -1.176 | 0.119 |
| Tb927.9.9520 | 79.380 | 7.672 | 121.460 | 15.471 | 9.600 | 26.958 | -1.177 | 0.215 |
| Tb927.8.5950 | 17.364 | 7.672 | 133.106 | 15.794 | 22.179 | 14.311 | -1.184 | 0.180 |
| Tb927.11.1970 | 27.287 | 30.686 | 63.225 | 121.191 | 38.731 | 49.256 | -1.184 | 0.282 |
| Tb927.5.3890 | 7.442 | 61.372 | 71.545 | 116.034 | 150.288 | 154.091 | -1.191 | 0.288 |
| Tb927.8.1020 | 332.404 | 118.909 | 31.613 | 218.853 | 289.652 | 306.185 | -1.191 | 0.291 |
| Tb927.6.4450 | 12.403 | 3.836 | 53.243 | 20.951 | 0.331 | 4.992 | -1.191 | 0.109 |
| Tb927.6.3190 | 218.295 | 107.401 | 49.915 | 262.043 | 249.597 | 225.312 | -1.194 | 0.399 |
| Tb927.6.4400 | 14.884 | 3.836 | 58.234 | 19.661 | 0.331 | 6.323 | -1.194 | 0.111 |
| Tb927.7.5500 | 126.512 | 61.372 | 1.664 | 155.679 | 116.854 | 149.764 | -1.198 | 0.190 |
| Tb927.3.3810 | 255.504 | 134.252 | 271.204 | 157.613 | 391.940 | 375.076 | -1.199 | 0.524 |
| Tb927.11.7290 | 176.124 | 80.551 | 29.949 | 190.167 | 198.287 | 167.403 | -1.202 | 0.342 |
| Tb927.9.10930 | 44.651 | 111.237 | 59.898 | 238.192 | 283.031 | 246.612 | -1.202 | 0.693 |
| Tb927.10.1420 | 1309.769 | 164.938 | 206.315 | 404.829 | 362.479 | 371.415 | -1.202 | 0.366 |
| Tb927.3.5590 | 300.155 | 180.281 | 454.225 | 508.938 | 333.017 | 402.699 | -1.202 | 0.711 |
| Tb927.1.560 | 198.450 | 92.058 | 188.013 | 171.150 | 174.453 | 290.875 | -1.205 | 0.606 |
| Tb927.8.900 | 59.535 | 38.358 | 33.277 | 102.174 | 52.303 | 110.826 | -1.205 | 0.376 |
| Tb927.6.1600 | 42.171 | 11.507 | 8.319 | 32.554 | 8.938 | 38.273 | -1.208 | 0.181 |
| Tb927.4.2300 | 218.295 | 168.773 | 267.876 | 332.631 | 415.775 | 422.668 | -1.210 | 0.839 |
| Tb927.11.5650 | 146.357 | 149.595 | 38.268 | 304.267 | 390.947 | 345.456 | -1.213 | 0.452 |
| Tb927.10.8400 | 54.574 | 15.343 | 294.498 | 33.199 | 42.041 | 31.950 | -1.220 | 0.265 |
| Tb927.11.10860 | 2.481 | 49.865 | 51.579 | 126.348 | 103.613 | 118.813 | -1.221 | 0.255 |
| Tb927.8.2050 | 121.551 | 49.865 | 141.425 | 99.918 | 136.054 | 113.155 | -1.223 | 0.584 |
| Tb927.9.12950 | 136.434 | 11.507 | 4.991 | 23.207 | 18.869 | 38.606 | -1.225 | 0.170 |
| Tb927.10.13390 | 14.884 | 3.836 | 144.753 | 19.017 | 5.296 | 2.662 | -1.230 | 0.135 |
| Tb927.10.13690 | 24.806 | 3.836 | 109.813 | 17.083 | 5.959 | 3.994 | -1.233 | 0.150 |
| Tb927.10.3640 | 81.861 | 95.894 | 136.434 | 255.919 | 178.426 | 241.952 | -1.233 | 0.621 |
| Tb927.4.2480 | 255.504 | 84.387 | 64.889 | 200.158 | 184.384 | 211.334 | -1.235 | 0.423 |
| Tb927.11.8150 | 141.396 | 76.715 | 242.919 | 124.092 | 227.749 | 190.034 | -1.235 | 0.546 |
| Tb927.10.6415 | 79.380 | 23.015 | 23.294 | 69.620 | 44.027 | 48.923 | -1.236 | 0.306 |
| Tb927.7.4290 | 468.838 | 118.909 | 1600.603 | 292.341 | 252.576 | 296.200 | -1.237 | 0.496 |
| Tb927.6.4680 | 451.474 | 329.875 | 489.166 | 883.792 | 722.640 | 735.176 | -1.243 | 1.074 |
| Tb927.10.11040 | 213.334 | 141.923 | 58.234 | 301.688 | 418.754 | 288.546 | -1.245 | 0.461 |
| Tb927.8.7170 | 136.434 | 80.551 | 13.311 | 189.522 | 189.350 | 195.026 | -1.248 | 0.306 |
| Tb927.10.12720 | 49.612 | 11.507 | 1.664 | 9.025 | 17.545 | 55.579 | -1.251 | 0.153 |
| Tb927.8.3300 | 176.124 | 157.266 | 297.825 | 391.292 | 391.940 | 341.130 | -1.253 | 0.765 |
| Tb927.9.9080 | 141.396 | 53.701 | 9.983 | 72.521 | 143.336 | 169.400 | -1.258 | 0.255 |
| Tb927.5.2680 | 1252.715 | 46.029 | 51.579 | 116.679 | 98.647 | 115.152 | -1.259 | 0.248 |
| Tb927.10.10670 | 22.326 | 7.672 | 8.319 | 18.050 | 19.531 | 17.639 | -1.263 | 0.202 |
| Tb927.8.2920 | 24.806 | 15.343 | 43.260 | 32.232 | 29.462 | 49.256 | -1.269 | 0.306 |
| Tb927.5.3500 | 540.776 | 99.730 | 424.276 | 248.184 | 259.859 | 214.995 | -1.273 | 0.863 |

| | | | | | | | | |
|---|---|---|---|---|---|---|---|---|
| Tb927.10.4760 | 121.551 | 61.372 | 246.247 | 185.654 | 145.322 | 115.152 | -1.277 | 0.542 |
| Tb927.3.830 | 91.783 | 53.701 | 101.494 | 141.819 | 92.027 | 157.752 | -1.281 | 0.573 |
| Tb927.10.9910 | 1096.436 | 115.073 | 206.315 | 307.490 | 246.949 | 285.218 | -1.282 | 0.419 |
| Tb927.10.3700 | 166.202 | 95.894 | 46.587 | 158.257 | 265.156 | 277.896 | -1.286 | 0.447 |
| Tb927.8.630 | 171.163 | 141.923 | 221.289 | 345.201 | 313.155 | 380.401 | -1.287 | 0.901 |
| Tb927.11.4630 | 91.783 | 107.401 | 414.293 | 369.697 | 198.287 | 218.323 | -1.287 | 0.411 |
| Tb927.10.4230 | 136.434 | 168.773 | 454.225 | 369.375 | 444.905 | 424.332 | -1.291 | 0.544 |
| Tb927.10.15520 | 109.147 | 95.894 | 409.302 | 193.390 | 305.872 | 205.343 | -1.292 | 0.456 |
| Tb927.9.10080 | 148.837 | 49.865 | 459.217 | 132.150 | 130.426 | 104.169 | -1.294 | 0.471 |
| Tb927.2.5850 | 4.961 | 42.193 | 8.319 | 86.703 | 112.881 | 110.826 | -1.294 | 0.478 |
| Tb927.10.9350 | 302.636 | 126.580 | 331.102 | 361.639 | 343.279 | 228.307 | -1.297 | 0.806 |
| Tb927.11.8240 | 96.744 | 53.701 | 33.277 | 211.440 | 106.592 | 77.877 | -1.297 | 0.381 |
| Tb927.5.2370 | 143.876 | 61.372 | 101.494 | 165.993 | 118.509 | 168.734 | -1.300 | 0.635 |
| Tb927.11.3240 | 2.481 | 53.701 | 66.553 | 154.390 | 86.068 | 157.419 | -1.304 | 0.259 |
| Tb927.8.7740 | 426.667 | 214.803 | 239.591 | 666.873 | 443.912 | 481.908 | -1.305 | 0.759 |
| Tb927.7.3400 | 57.054 | 46.029 | 86.519 | 101.852 | 86.730 | 155.089 | -1.315 | 0.519 |
| Tb927.1.1750 | 69.457 | 34.522 | 1.664 | 46.414 | 91.696 | 119.811 | -1.316 | 0.211 |
| Tb927.10.4880 | 260.466 | 222.474 | 588.995 | 575.012 | 506.477 | 582.084 | -1.318 | 0.727 |
| Tb927.7.7170 | 8548.230 | 65.208 | 211.306 | 231.745 | 142.343 | 114.154 | -1.320 | 0.249 |
| Tb927.10.10900 | 9.922 | 7.672 | 18.302 | 21.918 | 15.558 | 19.969 | -1.320 | 0.221 |
| Tb927.7.2020 | 24.806 | 26.850 | 114.804 | 56.728 | 82.096 | 62.568 | -1.322 | 0.335 |
| Tb927.7.1830 | 225.737 | 138.087 | 439.251 | 288.473 | 415.444 | 336.138 | -1.328 | 0.719 |
| Tb927.11.10400 | 14.884 | 11.507 | 8.319 | 42.868 | 25.489 | 18.305 | -1.328 | 0.253 |
| Tb927.11.7600 | 17.364 | 30.686 | 16.638 | 39.323 | 90.702 | 101.174 | -1.328 | 0.381 |
| Tb927.10.8230 | 230.698 | 111.237 | 652.221 | 321.672 | 257.211 | 259.259 | -1.329 | 0.591 |
| Tb927.10.15860 | 59.535 | 11.507 | 1.664 | 20.628 | 49.986 | 16.308 | -1.332 | 0.172 |
| Tb927.10.240 | 188.527 | 168.773 | 598.978 | 508.615 | 429.678 | 343.127 | -1.340 | 0.574 |
| Tb927.2.4380 | 66.977 | 88.223 | 41.596 | 213.696 | 236.025 | 221.651 | -1.343 | 0.747 |
| Tb927.10.13750 | 49.612 | 34.522 | 119.796 | 65.753 | 85.075 | 112.157 | -1.344 | 0.447 |
| Tb927.9.9670 | 42.171 | 69.044 | 144.753 | 162.770 | 170.150 | 193.362 | -1.345 | 0.494 |
| Tb927.11.12960 | 14.884 | 57.536 | 48.251 | 137.307 | 127.778 | 173.727 | -1.346 | 0.486 |
| Tb927.7.5090 | 225.737 | 46.029 | 118.132 | 120.546 | 112.219 | 118.480 | -1.347 | 0.605 |
| Tb927.7.2580 | 369.613 | 99.730 | 221.289 | 247.861 | 223.446 | 290.210 | -1.348 | 0.782 |
| Tb927.11.10970 | 109.147 | 34.522 | 103.157 | 115.389 | 77.792 | 70.888 | -1.350 | 0.551 |
| Tb927.11.2230 | 508.528 | 76.715 | 26.621 | 198.225 | 166.839 | 222.650 | -1.353 | 0.292 |
| Tb927.11.2200 | 218.295 | 65.208 | 144.753 | 184.043 | 126.123 | 191.365 | -1.358 | 0.680 |
| Tb927.3.3660 | 327.442 | 92.058 | 232.936 | 220.142 | 208.218 | 279.893 | -1.359 | 0.833 |
| Tb927.4.910 | 91.783 | 26.850 | 54.906 | 86.058 | 81.765 | 39.272 | -1.362 | 0.420 |
| Tb927.2.5210 | 22132.126 | 53.701 | 173.038 | 157.935 | 130.426 | 129.130 | -1.374 | 0.222 |
| Tb927.6.2160 | 875.660 | 337.547 | 700.472 | 838.990 | 858.363 | 930.868 | -1.376 | 1.296 |
| Tb927.11.13660 | 71.938 | 95.894 | 94.838 | 243.671 | 220.135 | 283.886 | -1.378 | 0.849 |
| Tb927.10.9620 | 44.651 | 7.672 | 119.796 | 29.653 | 13.903 | 16.308 | -1.379 | 0.260 |
| Tb927.3.1820 | 163.721 | 145.759 | 292.834 | 308.134 | 417.761 | 412.351 | -1.380 | 0.816 |
| Tb927.11.16310 | 198.450 | 69.044 | 6.655 | 178.563 | 143.998 | 219.654 | -1.388 | 0.271 |
| Tb927.10.10140 | 334.884 | 134.252 | 311.136 | 419.334 | 358.175 | 280.558 | -1.393 | 0.987 |
| Tb927.8.1700 | 181.086 | 138.087 | 204.651 | 311.035 | 465.098 | 313.506 | -1.395 | 0.921 |
| Tb927.10.8290 | 2.481 | 11.507 | 4.991 | 42.223 | 19.531 | 29.620 | -1.404 | 0.262 |
| Tb927.8.6540 | 257.985 | 61.372 | 505.804 | 126.670 | 185.708 | 175.391 | -1.406 | 0.676 |
| Tb927.11.15500 | 290.233 | 69.044 | 156.400 | 257.531 | 140.688 | 151.095 | -1.407 | 0.626 |
| Tb927.11.11590 | 1203.103 | 157.266 | 252.902 | 487.342 | 405.844 | 360.765 | -1.410 | 0.518 |
| Tb927.8.1320 | 148.837 | 57.536 | 96.502 | 196.291 | 129.764 | 132.791 | -1.411 | 0.670 |
| Tb927.11.8720 | 198.450 | 141.923 | 197.996 | 425.458 | 361.155 | 347.453 | -1.413 | 1.114 |
| Tb927.1.1150 | 101.706 | 69.044 | 6.655 | 164.059 | 202.260 | 185.708 | -1.414 | 0.329 |
| Tb927.10.11360 | 44.651 | 38.358 | 113.140 | 102.174 | 93.351 | 111.158 | -1.414 | 0.522 |
| Tb927.11.16840 | 76.899 | 88.223 | 427.604 | 212.084 | 228.080 | 265.915 | -1.416 | 0.458 |
| Tb927.5.1500 | 29.767 | 7.672 | 6.655 | 16.438 | 30.455 | 14.644 | -1.419 | 0.216 |
| Tb927.10.5200 | 27.287 | 38.358 | 74.872 | 114.745 | 87.392 | 106.166 | -1.422 | 0.496 |
| Tb927.7.1960 | 37.209 | 26.850 | 111.477 | 68.009 | 77.461 | 70.888 | -1.425 | 0.445 |
| Tb927.10.1800 | 148.837 | 61.372 | 99.830 | 159.869 | 194.646 | 142.110 | -1.432 | 0.750 |
| Tb927.11.11810 | 429.148 | 161.102 | 467.536 | 471.871 | 392.933 | 438.976 | -1.432 | 1.239 |
| Tb927.11.9440 | 228.217 | 237.817 | 692.153 | 643.988 | 679.937 | 602.052 | -1.433 | 0.696 |
| Tb927.4.5120 | 121.551 | 61.372 | 76.536 | 228.522 | 125.461 | 144.439 | -1.437 | 0.644 |
| Tb927.3.4230 | 49.612 | 34.522 | 93.174 | 124.736 | 103.944 | 52.251 | -1.440 | 0.477 |
| Tb927.11.6220 | 406.822 | 76.715 | 186.349 | 195.646 | 232.384 | 198.687 | -1.445 | 0.726 |
| Tb927.10.2580 | 290.233 | 65.208 | 1.664 | 195.646 | 213.846 | 124.138 | -1.448 | 0.222 |
| Tb927.10.3210 | 109.147 | 23.015 | 104.821 | 48.992 | 74.151 | 65.231 | -1.448 | 0.551 |
| Tb927.11.15000 | 151.318 | 53.701 | 49.915 | 173.406 | 106.923 | 159.749 | -1.450 | 0.528 |
| Tb927.11.2860 | 2.481 | 34.522 | 21.630 | 58.984 | 92.689 | 131.460 | -1.451 | 0.360 |
| Tb927.7.1110 | 295.194 | 111.237 | 359.387 | 346.490 | 245.625 | 321.827 | -1.454 | 1.022 |
| Tb927.11.12380 | 203.411 | 118.909 | 51.579 | 254.952 | 375.720 | 348.119 | -1.456 | 0.560 |
| Tb927.9.15060 | 128.992 | 30.686 | 31.613 | 119.257 | 86.399 | 46.926 | -1.456 | 0.383 |
| Tb927.9.8450 | 81.861 | 92.058 | 109.813 | 329.730 | 207.887 | 220.985 | -1.458 | 0.818 |
| Tb927.10.12520 | 64.496 | 53.701 | 242.919 | 112.488 | 190.012 | 140.778 | -1.460 | 0.494 |
| Tb927.11.8080 | 19.845 | 19.179 | 9.983 | 40.934 | 50.979 | 66.562 | -1.462 | 0.401 |
| Tb927.7.2280 | 349.768 | 118.909 | 256.230 | 430.615 | 258.866 | 297.532 | -1.468 | 0.912 |
| Tb927.11.12810 | 22.326 | 11.507 | 14.974 | 43.513 | 28.469 | 23.629 | -1.470 | 0.324 |
| Tb927.4.790 | 101.706 | 19.179 | 1.664 | 44.480 | 64.551 | 50.587 | -1.472 | 0.221 |
| Tb927.10.11440 | 116.589 | 26.850 | 116.468 | 89.926 | 63.889 | 70.223 | -1.476 | 0.620 |
| Tb927.4.1030 | 334.884 | 76.715 | 244.583 | 217.241 | 220.797 | 202.348 | -1.476 | 0.995 |
| Tb927.10.3140 | 253.024 | 103.566 | 221.289 | 263.977 | 290.645 | 310.844 | -1.478 | 1.126 |
| Tb927.7.4070 | 32.248 | 53.701 | 186.349 | 182.431 | 143.998 | 122.807 | -1.480 | 0.439 |

| | | | | | | | | |
|---|---|---|---|---|---|---|---|---|
| Tb927.10.1540 | 34.729 | 65.208 | 161.391 | 126.993 | 213.184 | 205.343 | -1.480 | 0.480 |
| Tb927.11.3820 | 101.706 | 88.223 | 237.928 | 252.374 | 274.093 | 212.000 | -1.480 | 0.726 |
| Tb927.5.1350 | 272.869 | 130.416 | 144.753 | 337.143 | 361.486 | 395.045 | -1.483 | 0.926 |
| Tb927.10.6650 | 17.364 | 15.343 | 9.983 | 47.381 | 43.365 | 38.273 | -1.487 | 0.389 |
| Tb927.7.5390 | 362.171 | 295.354 | 1059.859 | 955.990 | 779.577 | 748.488 | -1.487 | 0.755 |
| Tb927.10.12980 | 39.690 | 34.522 | 3.328 | 100.885 | 110.895 | 79.541 | -1.492 | 0.346 |
| Tb927.7.5210 | 17.364 | 7.672 | 3.328 | 20.306 | 20.193 | 24.295 | -1.493 | 0.237 |
| Tb927.6.350 | 171.163 | 95.894 | 164.719 | 290.407 | 292.962 | 227.642 | -1.495 | 1.062 |
| Tb927.8.4530 | 39.690 | 30.686 | 58.234 | 86.703 | 65.544 | 108.496 | -1.502 | 0.574 |
| Tb927.3.1360 | 104.186 | 46.029 | 63.225 | 123.447 | 137.047 | 131.460 | -1.505 | 0.732 |
| Tb927.5.2300 | 116.589 | 53.701 | 1.664 | 184.043 | 122.481 | 150.763 | -1.505 | 0.267 |
| Tb927.7.300 | 250.543 | 126.580 | 444.242 | 504.747 | 354.203 | 219.654 | -1.506 | 0.739 |
| Tb927.10.14890 | 240.621 | 61.372 | 281.187 | 177.596 | 177.432 | 171.064 | -1.515 | 1.025 |
| Tb927.9.15050 | 29.767 | 46.029 | 13.311 | 142.142 | 93.682 | 159.083 | -1.516 | 0.590 |
| Tb927.5.3010 | 128.992 | 49.865 | 4.991 | 169.861 | 105.599 | 152.760 | -1.517 | 0.307 |
| Tb927.10.13550 | 2.481 | 7.672 | 3.328 | 14.182 | 20.193 | 31.617 | -1.520 | 0.244 |
| Tb927.3.3890 | 426.667 | 280.011 | 1079.825 | 802.568 | 746.143 | 860.312 | -1.520 | 0.885 |
| Tb927.11.5630 | 116.589 | 65.208 | 8.319 | 202.737 | 163.198 | 195.692 | -1.522 | 0.370 |
| Tb927.11.1390 | 7.442 | 88.223 | 161.391 | 263.333 | 217.818 | 281.890 | -1.528 | 0.354 |
| Tb927.10.2360 | 151.318 | 57.536 | 66.553 | 138.918 | 157.240 | 208.672 | -1.548 | 0.684 |
| Tb927.9.10100 | 702.017 | 579.200 | 1690.450 | 1819.154 | 1598.547 | 1667.042 | -1.549 | 0.991 |
| Tb927.10.3040 | 2.481 | 11.507 | 1.664 | 27.075 | 47.999 | 26.292 | -1.554 | 0.309 |
| Tb927.5.3690 | 133.954 | 42.193 | 56.570 | 106.364 | 167.833 | 98.179 | -1.557 | 0.599 |
| Tb927.6.160 | 354.729 | 161.102 | 597.315 | 453.177 | 502.174 | 467.597 | -1.558 | 1.167 |
| Tb927.6.2000 | 4.961 | 26.850 | 53.243 | 90.249 | 71.834 | 75.881 | -1.563 | 0.360 |
| Tb927.2.4950 | 401.861 | 153.430 | 211.306 | 368.085 | 533.953 | 457.946 | -1.563 | 0.982 |
| Tb927.8.3200 | 131.473 | 53.701 | 8.319 | 137.629 | 135.723 | 203.014 | -1.564 | 0.360 |
| Tb927.6.4780 | 739.226 | 187.952 | 1154.697 | 432.549 | 684.241 | 553.462 | -1.567 | 1.123 |
| Tb927.1.1220 | 332.404 | 76.715 | 66.553 | 279.448 | 156.247 | 248.609 | -1.572 | 0.525 |
| Tb927.3.680 | 121.551 | 61.372 | 11.647 | 200.481 | 176.439 | 172.395 | -1.577 | 0.419 |
| Tb927.2.2520 | 24.806 | 23.015 | 76.536 | 76.389 | 65.213 | 64.898 | -1.581 | 0.484 |
| Tb927.10.13650 | 109.147 | 26.850 | 96.502 | 88.959 | 55.613 | 96.848 | -1.584 | 0.635 |
| Tb927.8.7050 | 131.473 | 53.701 | 154.736 | 141.175 | 193.653 | 148.766 | -1.586 | 0.927 |
| Tb927.1.4340 | 538.295 | 126.580 | 166.383 | 378.077 | 393.927 | 371.748 | -1.591 | 0.745 |
| Tb927.4.4110 | 4.961 | 3.836 | 3.328 | 2.901 | 18.538 | 13.312 | -1.594 | 0.172 |
| Tb927.5.1510 | 4.961 | 57.536 | 4.991 | 234.646 | 152.605 | 134.122 | -1.595 | 0.705 |
| Tb927.10.15440 | 146.357 | 103.566 | 261.221 | 376.466 | 257.211 | 305.519 | -1.596 | 0.970 |
| Tb927.7.4060 | 22.326 | 46.029 | 164.719 | 178.886 | 117.516 | 121.808 | -1.599 | 0.444 |
| Tb927.6.3760 | 354.729 | 76.715 | 269.540 | 286.217 | 222.453 | 189.701 | -1.601 | 1.043 |
| Tb927.7.5350 | 453.954 | 195.624 | 319.455 | 646.244 | 520.711 | 615.365 | -1.603 | 1.364 |
| Tb927.8.3370 | 91.783 | 49.865 | 412.630 | 148.910 | 167.833 | 138.116 | -1.604 | 0.562 |
| Tb927.11.16970 | 24.806 | 23.015 | 26.621 | 75.744 | 67.530 | 66.895 | -1.606 | 0.599 |
| Tb927.10.3650 | 248.062 | 111.237 | 339.421 | 440.929 | 267.804 | 307.516 | -1.607 | 1.057 |
| Tb927.5.309b | 178.605 | 49.865 | 109.813 | 158.257 | 135.723 | 161.745 | -1.607 | 0.876 |
| Tb927.11.5080 | 99.225 | 69.044 | 134.770 | 173.729 | 194.315 | 263.252 | -1.608 | 0.946 |
| Tb927.4.4920 | 91.783 | 11.507 | 1.664 | 5.802 | 51.972 | 47.592 | -1.610 | 0.199 |
| Tb927.7.3510 | 89.302 | 57.536 | 158.064 | 176.952 | 167.502 | 182.380 | -1.610 | 0.893 |
| Tb927.11.15150 | 141.396 | 80.551 | 444.242 | 335.531 | 202.260 | 200.018 | -1.610 | 0.662 |
| Tb927.8.4510 | 124.031 | 38.358 | 119.796 | 149.555 | 62.565 | 139.447 | -1.611 | 0.645 |
| Tb927.11.16180 | 389.458 | 134.252 | 196.332 | 527.954 | 381.347 | 321.494 | -1.612 | 0.936 |
| Tb927.11.1860 | 14.884 | 3.836 | 8.319 | 10.959 | 13.572 | 10.650 | -1.612 | 0.211 |
| Tb927.3.960 | 57.054 | 38.358 | 71.545 | 130.860 | 122.481 | 99.843 | -1.618 | 0.794 |
| Tb927.3.2610 | 220.776 | 53.701 | 89.847 | 172.117 | 155.584 | 167.070 | -1.619 | 0.745 |
| Tb927.11.9880 | 66.977 | 49.865 | 267.876 | 197.258 | 135.392 | 127.133 | -1.620 | 0.572 |
| Tb927.8.4930 | 119.070 | 19.179 | 73.208 | 69.943 | 37.075 | 70.223 | -1.623 | 0.534 |
| Tb927.4.4970 | 101.706 | 19.179 | 99.830 | 102.819 | 58.592 | 15.975 | -1.624 | 0.394 |
| Tb927.8.680 | 4.961 | 19.179 | 103.157 | 83.802 | 36.082 | 57.576 | -1.625 | 0.296 |
| Tb927.7.2570 | 24.806 | 42.193 | 404.310 | 128.282 | 131.419 | 131.127 | -1.626 | 0.378 |
| Tb927.8.4800 | 2.481 | 26.850 | 11.647 | 68.976 | 99.640 | 80.207 | -1.627 | 0.503 |
| Tb927.4.2270 | 84.341 | 72.879 | 197.996 | 185.010 | 221.791 | 270.241 | -1.631 | 0.796 |
| Tb927.10.9660 | 699.536 | 57.536 | 194.668 | 101.207 | 174.453 | 261.255 | -1.637 | 0.576 |
| Tb927.11.670 | 7.442 | 38.358 | 83.191 | 153.100 | 93.020 | 113.488 | -1.644 | 0.407 |
| Tb927.2.2140 | 37.209 | 46.029 | 88.183 | 166.315 | 118.840 | 149.099 | -1.653 | 0.709 |
| Tb927.7.1690 | 124.031 | 72.879 | 317.791 | 188.233 | 244.963 | 255.265 | -1.655 | 0.800 |
| Tb927.8.3060 | 203.411 | 84.387 | 169.711 | 216.919 | 277.404 | 304.853 | -1.658 | 1.176 |
| Tb927.9.9260 | 47.132 | 15.343 | 51.579 | 84.447 | 19.862 | 41.268 | -1.661 | 0.402 |
| Tb927.11.2130 | 101.706 | 61.372 | 188.013 | 158.580 | 211.860 | 212.000 | -1.661 | 0.905 |
| Tb927.1.2850 | 2.481 | 3.836 | 29.949 | 11.281 | 13.572 | 11.648 | -1.665 | 0.193 |
| Tb927.4.2740 | 4.961 | 30.686 | 1.664 | 31.265 | 134.067 | 126.800 | -1.666 | 0.419 |
| Tb927.6.4590 | 245.582 | 53.701 | 249.574 | 133.761 | 192.991 | 186.040 | -1.670 | 1.055 |
| Tb927.7.5160 | 104.186 | 42.193 | 109.813 | 148.910 | 131.088 | 123.139 | -1.671 | 0.962 |
| Tb927.10.13440 | 126.512 | 138.087 | 81.528 | 378.722 | 427.692 | 513.192 | -1.671 | 1.228 |
| Tb927.8.2810 | 471.319 | 95.894 | 74.872 | 246.572 | 313.155 | 357.770 | -1.673 | 0.566 |
| Tb927.10.2530 | 57.054 | 34.522 | 540.744 | 105.720 | 106.592 | 118.813 | -1.677 | 0.448 |
| Tb927.9.10850 | 2.481 | 19.179 | 1.664 | 87.670 | 49.324 | 47.259 | -1.679 | 0.455 |
| Tb927.8.4460 | 2.481 | 34.522 | 41.596 | 91.216 | 110.895 | 130.461 | -1.683 | 0.409 |
| Tb927.2.900 | 12.403 | 3.836 | 1.664 | 15.794 | 6.290 | 14.976 | -1.687 | 0.190 |
| Tb927.1.3850 | 610.233 | 310.697 | 369.370 | 1067.834 | 953.368 | 991.439 | -1.692 | 1.506 |
| Tb927.10.8160 | 84.341 | 72.879 | 252.902 | 243.349 | 171.805 | 292.207 | -1.694 | 0.727 |
| Tb927.10.7540 | 27.287 | 19.179 | 9.983 | 48.670 | 63.889 | 73.884 | -1.696 | 0.494 |
| Tb927.10.7760 | 69.457 | 15.343 | 1.664 | 45.124 | 70.510 | 33.947 | -1.700 | 0.272 |

| | | | | | | | | |
|---|---|---|---|---|---|---|---|---|
| Tb927.10.10380 | 126.512 | 69.044 | 28.285 | 265.266 | 178.426 | 229.639 | -1.701 | 0.629 |
| Tb927.11.4070 | 66.977 | 38.358 | 86.519 | 181.464 | 98.647 | 94.185 | -1.702 | 0.727 |
| Tb927.5.1380 | 431.629 | 69.044 | 171.374 | 265.589 | 228.080 | 180.383 | -1.702 | 0.838 |
| Tb927.3.720 | 2.481 | 11.507 | 118.132 | 48.992 | 32.772 | 30.951 | -1.707 | 0.262 |
| Tb927.1.1550 | 2.481 | 42.193 | 3.328 | 130.538 | 131.750 | 151.428 | -1.709 | 0.784 |
| Tb927.11.5240 | 114.109 | 88.223 | 186.349 | 255.597 | 293.955 | 320.828 | -1.717 | 1.165 |
| Tb927.10.2550 | 14.884 | 30.686 | 1653.846 | 71.877 | 106.261 | 125.136 | -1.720 | 0.297 |
| Tb927.10.12050 | 213.334 | 115.073 | 242.919 | 331.986 | 371.747 | 436.313 | -1.723 | 1.463 |
| Tb927.4.3690 | 4.961 | 38.358 | 141.425 | 152.778 | 89.047 | 138.449 | -1.725 | 0.359 |
| Tb927.8.5910 | 62.016 | 53.701 | 24.957 | 135.695 | 239.666 | 157.752 | -1.726 | 0.731 |
| Tb927.10.9560 | 312.559 | 172.609 | 623.936 | 697.170 | 375.389 | 657.964 | -1.741 | 1.032 |
| Tb927.4.4650 | 344.807 | 76.715 | 806.957 | 230.134 | 292.631 | 248.941 | -1.745 | 0.987 |
| Tb927.11.14730 | 146.357 | 30.686 | 9.983 | 145.365 | 94.675 | 69.890 | -1.751 | 0.389 |
| Tb927.6.3740 | 91.783 | 15.343 | 64.889 | 49.637 | 51.641 | 53.915 | -1.753 | 0.622 |
| Tb927.7.5620 | 74.419 | 23.015 | 28.285 | 114.422 | 47.999 | 70.556 | -1.755 | 0.533 |
| Tb927.11.4040 | 148.837 | 34.522 | 28.285 | 93.472 | 118.178 | 139.114 | -1.760 | 0.544 |
| Tb927.11.11550 | 99.225 | 26.850 | 18.302 | 69.620 | 106.261 | 97.180 | -1.761 | 0.497 |
| Tb927.9.3100 | 156.279 | 49.865 | 39.932 | 193.068 | 155.253 | 160.081 | -1.765 | 0.668 |
| Tb927.7.190 | 17.364 | 19.179 | 93.174 | 45.124 | 88.385 | 62.235 | -1.766 | 0.447 |
| Tb927.10.8370 | 2.481 | 19.179 | 23.294 | 61.562 | 56.275 | 78.210 | -1.769 | 0.428 |
| Tb927.11.10470 | 240.621 | 95.894 | 612.289 | 215.307 | 405.182 | 359.767 | -1.769 | 0.877 |
| Tb927.6.4030 | 257.985 | 69.044 | 9.983 | 217.564 | 198.949 | 290.875 | -1.772 | 0.405 |
| Tb927.8.2870 | 7.442 | 7.672 | 24.957 | 23.851 | 22.841 | 31.950 | -1.773 | 0.338 |
| Tb927.2.2510 | 47.132 | 19.179 | 71.545 | 78.323 | 61.241 | 57.243 | -1.774 | 0.652 |
| Tb927.10.6370 | 99.225 | 3.836 | 53.243 | 21.273 | 5.296 | 12.980 | -1.781 | 0.272 |
| Tb927.9.9290 | 64.496 | 34.522 | 158.064 | 76.711 | 116.192 | 163.409 | -1.783 | 0.668 |
| Tb927.11.400 | 235.659 | 76.715 | 14.974 | 261.076 | 259.197 | 274.568 | -1.788 | 0.467 |
| Tb927.6.1850 | 478.760 | 42.193 | 34.940 | 140.530 | 143.336 | 153.758 | -1.790 | 0.456 |
| Tb927.9.2060 | 439.070 | 76.715 | 1871.807 | 377.755 | 189.350 | 229.306 | -1.791 | 0.695 |
| Tb927.4.480 | 1235.351 | 268.503 | 878.502 | 838.990 | 971.906 | 978.793 | -1.792 | 1.896 |
| Tb927.11.11490 | 208.372 | 53.701 | 21.630 | 137.629 | 222.122 | 203.347 | -1.805 | 0.505 |
| Tb927.11.14180 | 265.427 | 72.879 | 183.021 | 239.803 | 233.377 | 292.539 | -1.808 | 1.294 |
| Tb927.8.4560 | 106.667 | 57.536 | 13.311 | 202.737 | 177.763 | 227.309 | -1.816 | 0.564 |
| Tb927.8.810 | 138.915 | 46.029 | 6.655 | 177.919 | 180.412 | 131.793 | -1.828 | 0.425 |
| Tb927.11.960 | 305.117 | 92.058 | 93.174 | 314.581 | 292.962 | 375.076 | -1.831 | 0.885 |
| Tb927.8.2230 | 81.861 | 46.029 | 11.647 | 188.555 | 145.985 | 157.419 | -1.833 | 0.575 |
| Tb927.9.10530 | 29.767 | 34.522 | 124.787 | 95.083 | 121.157 | 156.420 | -1.847 | 0.628 |
| Tb927.1.1890 | 706.978 | 168.773 | 153.072 | 781.617 | 637.896 | 403.032 | -1.848 | 0.750 |
| Tb927.10.9960 | 292.714 | 72.879 | 326.110 | 245.605 | 270.452 | 274.235 | -1.854 | 1.606 |
| Tb927.6.4270 | 89.302 | 15.343 | 14.974 | 42.546 | 63.889 | 60.571 | -1.859 | 0.451 |
| Tb927.11.7560 | 181.086 | 107.401 | 123.123 | 385.490 | 396.575 | 387.723 | -1.860 | 1.587 |
| Tb927.10.2000 | 96.744 | 61.372 | 201.323 | 250.440 | 223.446 | 196.025 | -1.863 | 1.069 |
| Tb927.8.3850 | 52.093 | 30.686 | 179.694 | 88.315 | 162.536 | 85.532 | -1.869 | 0.635 |
| Tb927.10.7960 | 2.481 | 26.850 | 129.779 | 96.695 | 95.006 | 102.838 | -1.870 | 0.360 |
| Tb927.11.8300 | 290.233 | 95.894 | 159.728 | 228.522 | 450.202 | 375.409 | -1.873 | 1.094 |
| Tb927.5.3745 | 2.481 | 7.672 | 124.787 | 11.603 | 47.006 | 25.959 | -1.877 | 0.260 |
| Tb927.11.5030 | 245.582 | 76.715 | 189.676 | 344.234 | 252.907 | 250.273 | -1.881 | 1.405 |
| Tb927.6.1740 | 84.341 | 15.343 | 169.711 | 47.381 | 63.558 | 58.574 | -1.881 | 0.659 |
| Tb927.10.7720 | 24.806 | 7.672 | 64.889 | 32.554 | 18.869 | 33.614 | -1.886 | 0.409 |
| Tb927.11.4660 | 220.776 | 72.879 | 168.047 | 289.440 | 233.046 | 285.550 | -1.886 | 1.462 |
| Tb927.10.5620 | 17.364 | 11.507 | 46.587 | 60.595 | 42.703 | 24.295 | -1.886 | 0.450 |
| Tb927.8.1780 | 39.690 | 95.894 | 316.127 | 243.994 | 407.499 | 414.015 | -1.889 | 0.618 |
| Tb927.9.13120 | 86.822 | 3.836 | 1.664 | 17.405 | 9.269 | 15.975 | -1.890 | 0.215 |
| Tb927.8.6650 | 320.000 | 84.387 | 151.408 | 472.516 | 229.073 | 238.957 | -1.893 | 0.954 |
| Tb927.6.1950 | 218.295 | 99.730 | 414.293 | 346.812 | 349.899 | 416.012 | -1.895 | 1.345 |
| Tb927.11.5370 | 124.031 | 7.672 | 8.319 | 0.322 | 43.365 | 41.934 | -1.895 | 0.213 |
| Tb927.8.6870 | 384.497 | 149.595 | 923.425 | 524.731 | 556.132 | 589.073 | -1.896 | 1.259 |
| Tb927.11.3410 | 2.481 | 15.343 | 113.140 | 31.265 | 53.296 | 87.529 | -1.902 | 0.320 |
| Tb927.3.800 | 44.651 | 61.372 | 68.217 | 254.952 | 223.446 | 211.001 | -1.905 | 1.262 |
| Tb927.10.4350 | 59.535 | 95.894 | 405.974 | 302.977 | 418.754 | 362.429 | -1.914 | 0.681 |
| Tb927.10.11980 | 305.117 | 103.566 | 113.140 | 438.673 | 286.342 | 451.622 | -1.921 | 1.032 |
| Tb927.10.16040 | 81.861 | 65.208 | 111.477 | 229.489 | 233.377 | 279.560 | -1.924 | 1.394 |
| Tb927.4.1980 | 285.272 | 80.551 | 517.451 | 382.590 | 277.404 | 258.260 | -1.926 | 1.274 |
| Tb927.10.11120 | 24.806 | 11.507 | 168.047 | 6.124 | 69.516 | 55.912 | -1.930 | 0.335 |
| Tb927.3.5030 | 287.752 | 34.522 | 176.366 | 157.290 | 154.591 | 84.201 | -1.935 | 0.944 |
| Tb927.9.6510 | 302.636 | 84.387 | 520.778 | 400.962 | 244.963 | 323.491 | -1.937 | 1.296 |
| Tb927.10.11880 | 39.690 | 19.179 | 6.655 | 96.050 | 55.613 | 68.892 | -1.939 | 0.510 |
| Tb927.7.6030 | 42.171 | 3.836 | 18.302 | 11.281 | 13.903 | 18.970 | -1.940 | 0.305 |
| Tb927.9.5620 | 320.000 | 69.044 | 309.472 | 255.919 | 270.452 | 270.241 | -1.943 | 1.772 |
| Tb927.2.5190 | 7.442 | 69.044 | 239.591 | 235.936 | 294.617 | 266.580 | -1.944 | 0.457 |
| Tb927.8.5060 | 141.396 | 19.179 | 63.225 | 45.447 | 122.150 | 54.248 | -1.947 | 0.605 |
| Tb927.6.2010 | 84.341 | 49.865 | 109.813 | 171.150 | 187.694 | 218.323 | -1.948 | 1.292 |
| Tb927.7.3970 | 71.938 | 95.894 | 329.438 | 411.276 | 320.769 | 382.065 | -1.953 | 0.844 |
| Tb927.11.17015 | 89.302 | 23.015 | 6.655 | 100.240 | 88.716 | 79.541 | -1.959 | 0.461 |
| Tb927.10.9950 | 7.442 | 15.343 | 18.302 | 76.711 | 49.655 | 52.917 | -1.962 | 0.583 |
| Tb927.8.1570 | 17.364 | 15.343 | 144.753 | 69.298 | 69.185 | 41.268 | -1.965 | 0.461 |
| Tb927.1.2710 | 156.279 | 38.358 | 24.957 | 76.711 | 155.584 | 217.990 | -1.968 | 0.573 |
| Tb927.11.7840 | 121.551 | 19.179 | 1.664 | 49.314 | 58.923 | 117.149 | -1.970 | 0.332 |
| Tb927.10.14370 | 148.837 | 61.372 | 126.451 | 300.077 | 203.253 | 217.990 | -1.970 | 1.386 |
| Tb927.1.4650 | 12.403 | 15.343 | 26.621 | 26.752 | 50.317 | 103.504 | -1.972 | 0.492 |
| Tb927.10.11020 | 89.302 | 19.179 | 111.477 | 88.959 | 68.523 | 68.559 | -1.974 | 0.865 |

| | | | | | | | | |
|---|---|---|---|---|---|---|---|---|
| Tb927.5.3350 | 84.341 | 26.850 | 53.243 | 107.331 | 118.509 | 92.188 | -1.981 | 0.954 |
| Tb927.10.13470 | 109.147 | 34.522 | 118.132 | 144.720 | 141.019 | 128.797 | -2.001 | 1.252 |
| Tb927.11.17010 | 4.961 | 7.672 | 74.872 | 29.975 | 35.420 | 26.958 | -2.005 | 0.345 |
| Tb927.9.8620 | 94.264 | 38.358 | 1119.757 | 139.563 | 165.184 | 157.086 | -2.005 | 0.575 |
| Tb927.11.10850 | 292.714 | 84.387 | 407.638 | 304.589 | 427.361 | 286.549 | -2.008 | 1.577 |
| Tb927.9.12490 | 47.132 | 34.522 | 84.855 | 97.017 | 154.922 | 165.073 | -2.010 | 0.954 |
| Tb927.9.6880 | 312.559 | 80.551 | 158.064 | 397.416 | 327.389 | 251.937 | -2.015 | 1.280 |
| Tb927.11.3760 | 2.481 | 19.179 | 13.311 | 66.075 | 119.833 | 46.926 | -2.017 | 0.548 |
| Tb927.9.2260 | 109.147 | 65.208 | 366.042 | 302.333 | 260.852 | 231.968 | -2.023 | 0.982 |
| Tb927.1.1760 | 29.767 | 11.507 | 98.166 | 16.438 | 57.268 | 67.228 | -2.029 | 0.460 |
| Tb927.4.3580 | 29.767 | 3.836 | 38.268 | 21.273 | 18.207 | 7.655 | -2.034 | 0.326 |
| Tb927.2.2190 | 22.326 | 11.507 | 4.991 | 31.265 | 56.275 | 53.915 | -2.035 | 0.479 |
| Tb927.3.3260 | 99.225 | 84.387 | 622.272 | 438.995 | 311.831 | 286.882 | -2.035 | 0.756 |
| Tb927.7.2105 | 116.589 | 49.865 | 211.306 | 112.488 | 247.942 | 253.601 | -2.037 | 0.991 |
| Tb927.4.3830 | 2.481 | 7.672 | 14.974 | 14.504 | 30.124 | 49.921 | -2.038 | 0.357 |
| Tb927.11.1890 | 203.411 | 115.073 | 271.204 | 428.036 | 505.153 | 487.566 | -2.041 | 2.047 |
| Tb927.11.9570 | 29.767 | 65.208 | 207.979 | 296.853 | 274.755 | 235.962 | -2.046 | 0.725 |
| Tb927.3.3680 | 66.977 | 42.193 | 126.451 | 175.340 | 237.680 | 111.158 | -2.050 | 0.982 |
| Tb927.9.6350 | 59.535 | 15.343 | 118.132 | 53.827 | 104.606 | 33.281 | -2.058 | 0.611 |
| Tb927.10.1690 | 4.961 | 7.672 | 84.855 | 36.744 | 22.841 | 36.609 | -2.063 | 0.354 |
| Tb927.10.4890 | 57.054 | 26.850 | 39.932 | 103.141 | 98.978 | 135.786 | -2.069 | 1.011 |
| Tb927.6.4720 | 57.054 | 15.343 | 61.562 | 55.761 | 109.240 | 28.622 | -2.073 | 0.603 |
| Tb927.10.4950 | 4.961 | 3.836 | 58.234 | 25.141 | 8.276 | 15.309 | -2.082 | 0.275 |
| Tb927.9.1500 | 76.899 | 15.343 | 48.251 | 76.067 | 53.958 | 64.898 | -2.082 | 0.774 |
| Tb927.7.7490 | 64.496 | 72.879 | 14.974 | 307.490 | 289.652 | 331.145 | -2.086 | 0.987 |
| Tb927.3.4640 | 292.714 | 72.879 | 66.553 | 377.755 | 284.355 | 266.580 | -2.087 | 0.910 |
| Tb927.6.1690 | 213.334 | 65.208 | 266.213 | 216.919 | 307.528 | 306.517 | -2.087 | 1.650 |
| Tb927.6.4710 | 76.899 | 42.193 | 151.408 | 235.613 | 195.970 | 109.494 | -2.096 | 1.005 |
| Tb927.3.3050 | 76.899 | 30.686 | 11.647 | 142.786 | 144.991 | 106.166 | -2.097 | 0.659 |
| Tb927.11.8270 | 359.690 | 69.044 | 1101.455 | 330.052 | 328.051 | 231.303 | -2.102 | 1.120 |
| Tb927.11.11430 | 37.209 | 38.358 | 226.281 | 230.134 | 168.495 | 96.515 | -2.105 | 0.667 |
| Tb927.7.4515 | 280.310 | 80.551 | 163.055 | 367.118 | 377.375 | 297.199 | -2.108 | 1.638 |
| Tb927.11.7160 | 2.481 | 7.672 | 96.502 | 42.868 | 49.986 | 6.989 | -2.117 | 0.299 |
| Tb927.8.3240 | 37.209 | 7.672 | 91.511 | 41.579 | 28.800 | 29.953 | -2.124 | 0.530 |
| Tb927.5.1700 | 176.124 | 30.686 | 359.387 | 140.530 | 109.240 | 152.094 | -2.126 | 1.117 |
| Tb927.1.3950 | 19.845 | 3.836 | 1.664 | 16.116 | 19.531 | 14.644 | -2.128 | 0.281 |
| Tb927.9.9450 | 466.357 | 122.744 | 21.630 | 605.310 | 446.229 | 558.787 | -2.129 | 0.588 |
| Tb927.11.16500 | 76.899 | 34.522 | 184.685 | 206.927 | 117.516 | 128.797 | -2.130 | 0.971 |
| Tb927.5.850 | 4.961 | 34.522 | 103.157 | 67.042 | 193.653 | 192.697 | -2.130 | 0.493 |
| Tb927.6.4540 | 334.884 | 118.909 | 254.566 | 483.797 | 572.021 | 511.861 | -2.136 | 2.316 |
| Tb927.8.2685 | 255.504 | 57.536 | 312.800 | 281.705 | 282.700 | 194.694 | -2.137 | 1.663 |
| Tb927.1.1680 | 96.744 | 34.522 | 341.085 | 138.596 | 144.991 | 174.059 | -2.144 | 0.924 |
| Tb927.6.1240 | 104.186 | 11.507 | 76.536 | 32.554 | 88.716 | 31.284 | -2.144 | 0.604 |
| Tb927.9.3800 | 2.481 | 19.179 | 148.081 | 61.562 | 104.606 | 89.526 | -2.152 | 0.409 |
| Tb927.9.11040 | 69.457 | 7.672 | 51.579 | 6.446 | 54.289 | 41.601 | -2.153 | 0.419 |
| Tb927.2.5750 | 59.535 | 61.372 | 372.698 | 229.489 | 294.948 | 294.869 | -2.154 | 0.814 |
| Tb927.10.16120 | 171.163 | 46.029 | 139.762 | 229.167 | 155.253 | 230.970 | -2.156 | 1.476 |
| Tb927.10.9090 | 183.566 | 34.522 | 29.949 | 190.811 | 104.937 | 167.403 | -2.161 | 0.704 |
| Tb927.10.16060 | 2.481 | 7.672 | 4.991 | 71.232 | 6.621 | 25.626 | -2.169 | 0.348 |
| Tb927.11.12370 | 44.651 | 42.193 | 68.217 | 200.803 | 178.757 | 190.367 | -2.171 | 1.422 |
| Tb927.8.6520 | 71.938 | 19.179 | 108.149 | 29.975 | 122.481 | 106.832 | -2.172 | 0.679 |
| Tb927.8.2540 | 109.147 | 72.879 | 269.540 | 296.531 | 352.879 | 346.455 | -2.187 | 1.376 |
| Tb927.11.11860 | 27.287 | 26.850 | 229.608 | 106.364 | 110.895 | 150.430 | -2.191 | 0.645 |
| Tb927.11.13690 | 101.706 | 19.179 | 86.519 | 64.141 | 98.316 | 100.508 | -2.192 | 0.995 |
| Tb927.9.4390 | 89.302 | 34.522 | 9.983 | 187.266 | 144.991 | 141.444 | -2.193 | 0.670 |
| Tb927.4.440 | 193.489 | 19.179 | 237.928 | 74.455 | 94.013 | 95.516 | -2.198 | 1.146 |
| Tb927.10.10970 | 4.961 | 3.836 | 14.974 | 20.306 | 11.917 | 20.634 | -2.200 | 0.331 |
| Tb927.1.1500 | 223.256 | 38.358 | 66.553 | 138.918 | 216.163 | 173.727 | -2.200 | 0.971 |
| Tb927.11.220 | 389.458 | 103.566 | 234.600 | 445.764 | 567.718 | 414.348 | -2.200 | 1.910 |
| Tb927.9.12510 | 200.931 | 95.894 | 525.770 | 361.639 | 445.236 | 517.519 | -2.203 | 1.385 |
| Tb927.10.15530 | 47.132 | 7.672 | 11.647 | 36.099 | 43.365 | 26.958 | -2.209 | 0.486 |
| Tb927.8.480 | 714.420 | 69.044 | 28.285 | 373.887 | 326.727 | 259.924 | -2.213 | 0.577 |
| Tb927.11.4920 | 444.032 | 23.015 | 444.242 | 115.712 | 127.778 | 78.543 | -2.222 | 1.275 |
| Tb927.6.1450 | 44.651 | 49.865 | 212.970 | 191.456 | 296.272 | 215.661 | -2.233 | 0.916 |
| Tb927.11.14830 | 54.574 | 15.343 | 103.157 | 18.372 | 72.496 | 125.802 | -2.235 | 0.578 |
| Tb927.9.14300 | 327.442 | 3.836 | 828.587 | 1.612 | 23.834 | 28.954 | -2.241 | 0.355 |
| Tb927.1.1380 | 158.760 | 49.865 | 139.762 | 233.357 | 192.991 | 282.222 | -2.244 | 1.733 |
| Tb927.7.2040 | 111.628 | 42.193 | 79.864 | 160.836 | 177.432 | 264.251 | -2.251 | 1.399 |
| Tb927.11.15170 | 272.869 | 23.015 | 28.285 | 99.596 | 122.812 | 109.494 | -2.265 | 0.642 |
| Tb927.9.9940 | 248.062 | 61.372 | 214.634 | 280.415 | 333.348 | 274.235 | -2.270 | 2.146 |
| Tb927.10.3250 | 114.109 | 46.029 | 414.293 | 142.464 | 244.301 | 280.891 | -2.273 | 0.996 |
| Tb927.10.11090 | 163.721 | 76.715 | 312.800 | 358.416 | 391.278 | 363.761 | -2.274 | 1.832 |
| Tb927.10.4460 | 9.922 | 3.836 | 1.664 | 11.926 | 16.883 | 26.958 | -2.277 | 0.320 |
| Tb927.10.10190 | 4.961 | 7.672 | 1.664 | 39.967 | 31.117 | 40.603 | -2.279 | 0.515 |
| Tb927.7.2700 | 44.651 | 23.015 | 14.974 | 90.249 | 95.337 | 151.095 | -2.286 | 0.876 |
| Tb927.11.490 | 27.287 | 11.507 | 64.889 | 35.455 | 89.709 | 43.265 | -2.287 | 0.634 |
| Tb927.2.940 | 24.806 | 19.179 | 191.340 | 102.497 | 93.351 | 86.863 | -2.297 | 0.664 |
| Tb927.10.12320 | 265.427 | 99.730 | 520.778 | 438.350 | 527.001 | 504.872 | -2.297 | 1.936 |
| Tb927.2.3000 | 262.946 | 61.372 | 292.834 | 338.755 | 255.887 | 311.842 | -2.300 | 2.176 |
| Tb927.10.14930 | 255.504 | 38.358 | 9695.131 | 169.861 | 196.963 | 200.684 | -2.302 | 0.570 |
| Tb927.3.2170 | 267.907 | 42.193 | 128.115 | 237.870 | 156.247 | 230.970 | -2.304 | 1.343 |

| | | | | | | | | |
|---|---|---|---|---|---|---|---|---|
| Tb927.8.2930 | 47.132 | 7.672 | 34.940 | 33.199 | 25.489 | 55.246 | -2.308 | 0.596 |
| Tb927.10.15610 | 136.434 | 23.015 | 16.638 | 147.299 | 93.682 | 101.174 | -2.309 | 0.667 |
| Tb927.10.11110 | 94.264 | 42.193 | 292.834 | 220.787 | 181.736 | 224.979 | -2.310 | 1.173 |
| Tb927.10.10920 | 17.364 | 3.836 | 18.302 | 23.207 | 16.221 | 17.639 | -2.310 | 0.405 |
| Tb927.7.6890 | 4.961 | 15.343 | 1.664 | 123.770 | 37.406 | 67.228 | -2.311 | 0.638 |
| Tb927.11.10210 | 29.767 | 19.179 | 34.940 | 83.802 | 134.730 | 67.560 | -2.314 | 0.951 |
| Tb927.11.210 | 52.093 | 7.672 | 8.319 | 52.860 | 41.710 | 20.301 | -2.319 | 0.465 |
| Tb927.7.3520 | 64.496 | 11.507 | 129.779 | 67.042 | 28.138 | 78.543 | -2.331 | 0.697 |
| Tb927.10.10950 | 9.922 | 3.836 | 13.311 | 21.273 | 17.545 | 19.303 | -2.337 | 0.401 |
| Tb927.5.4020 | 1924.964 | 26.850 | 212.970 | 126.348 | 195.970 | 85.199 | -2.339 | 0.718 |
| Tb927.11.5670 | 2.481 | 11.507 | 23.294 | 52.538 | 57.599 | 64.565 | -2.339 | 0.577 |
| Tb927.10.2760 | 151.318 | 49.865 | 642.238 | 165.348 | 230.066 | 363.428 | -2.343 | 0.991 |
| Tb927.11.10480 | 3639.075 | 122.744 | 467.536 | 596.608 | 624.986 | 650.310 | -2.346 | 0.963 |
| Tb927.6.1800 | 19.845 | 3.836 | 239.591 | 16.116 | 30.786 | 11.648 | -2.347 | 0.365 |
| Tb927.10.8150 | 62.016 | 15.343 | 232.936 | 86.381 | 81.434 | 67.893 | -2.356 | 0.811 |
| Tb927.4.3940 | 17.364 | 19.179 | 133.106 | 103.786 | 123.143 | 68.559 | -2.361 | 0.670 |
| Tb927.11.13250 | 62.016 | 65.208 | 231.272 | 268.167 | 381.678 | 358.769 | -2.366 | 1.210 |
| Tb927.10.13030 | 128.992 | 7.672 | 33.277 | 0.322 | 60.910 | 57.576 | -2.368 | 0.324 |
| Tb927.11.1560 | 57.054 | 34.522 | 104.821 | 223.365 | 174.784 | 137.783 | -2.372 | 1.340 |
| Tb927.10.8090 | 372.094 | 138.087 | 717.110 | 838.023 | 635.579 | 670.944 | -2.372 | 2.176 |
| Tb927.8.5650 | 2.481 | 57.536 | 48.251 | 206.605 | 358.506 | 334.141 | -2.381 | 0.772 |
| Tb927.9.12500 | 101.706 | 34.522 | 93.174 | 188.877 | 164.191 | 187.372 | -2.384 | 1.760 |
| Tb927.5.3320 | 27.287 | 11.507 | 69.881 | 77.034 | 47.668 | 55.912 | -2.387 | 0.745 |
| Tb927.8.1460 | 414.264 | 92.058 | 184.685 | 546.649 | 462.450 | 438.310 | -2.390 | 1.847 |
| Tb927.9.3870 | 1947.290 | 38.358 | 252.902 | 233.679 | 165.846 | 204.012 | -2.391 | 0.877 |
| Tb927.11.16480 | 34.729 | 11.507 | 6.655 | 67.686 | 48.993 | 64.898 | -2.395 | 0.638 |
| Tb927.9.2240 | 14.884 | 11.507 | 23.294 | 39.645 | 75.806 | 66.562 | -2.398 | 0.750 |
| Tb927.10.8350 | 22.326 | 19.179 | 144.753 | 129.249 | 92.689 | 82.204 | -2.402 | 0.731 |
| Tb927.4.880 | 193.489 | 80.551 | 224.617 | 469.615 | 422.064 | 388.056 | -2.405 | 2.727 |
| Tb927.10.15890 | 4.961 | 3.836 | 1.664 | 8.058 | 38.400 | 14.644 | -2.409 | 0.335 |
| Tb927.10.12430 | 27.287 | 7.672 | 49.915 | 43.835 | 30.786 | 47.592 | -2.409 | 0.651 |
| Tb927.11.2300 | 2.481 | 7.672 | 1.664 | 52.215 | 24.827 | 45.262 | -2.410 | 0.548 |
| Tb927.6.4700 | 81.861 | 26.850 | 3.328 | 169.861 | 109.571 | 148.766 | -2.410 | 0.600 |
| Tb927.9.10570 | 4.961 | 7.672 | 8.319 | 24.818 | 44.358 | 53.250 | -2.411 | 0.574 |
| Tb927.9.12720 | 42.171 | 3.836 | 103.157 | 47.058 | 8.607 | 5.658 | -2.414 | 0.364 |
| Tb927.1.4970 | 2.481 | 11.507 | 104.821 | 63.496 | 37.075 | 83.535 | -2.415 | 0.452 |
| Tb927.10.6870 | 270.388 | 57.536 | 179.694 | 348.102 | 227.418 | 345.456 | -2.416 | 1.904 |
| Tb927.6.1570 | 344.807 | 76.715 | 279.523 | 291.696 | 574.007 | 364.426 | -2.418 | 1.924 |
| Tb927.11.16730 | 62.016 | 15.343 | 19.966 | 77.678 | 61.241 | 108.496 | -2.426 | 0.817 |
| Tb927.10.4190 | 124.031 | 11.507 | 4.991 | 50.926 | 66.537 | 68.559 | -2.430 | 0.493 |
| Tb927.10.9820 | 54.574 | 19.179 | 1.664 | 141.819 | 83.089 | 85.199 | -2.430 | 0.545 |
| Tb927.11.10700 | 193.489 | 30.686 | 123.123 | 212.729 | 141.681 | 143.108 | -2.434 | 1.475 |
| Tb927.11.14250 | 550.699 | 26.850 | 69.881 | 151.489 | 106.261 | 180.383 | -2.443 | 0.798 |
| Tb927.11.6840 | 104.186 | 15.343 | 64.889 | 115.712 | 65.875 | 68.892 | -2.444 | 0.993 |
| Tb927.7.4420 | 84.341 | 49.865 | 244.583 | 381.300 | 225.763 | 207.673 | -2.445 | 1.257 |
| Tb927.10.14440 | 57.054 | 34.522 | 36.604 | 204.026 | 193.322 | 171.397 | -2.457 | 1.651 |
| Tb927.10.15320 | 29.767 | 15.343 | 226.281 | 61.885 | 79.447 | 112.157 | -2.461 | 0.688 |
| Tb927.3.5510 | 282.791 | 65.208 | 246.247 | 386.780 | 373.072 | 320.828 | -2.466 | 2.696 |
| Tb927.7.2010 | 22.326 | 11.507 | 119.796 | 57.050 | 66.537 | 67.560 | -2.469 | 0.691 |
| Tb927.5.2500 | 334.884 | 107.401 | 768.689 | 484.119 | 630.282 | 670.278 | -2.470 | 1.954 |
| Tb927.11.7090 | 7.442 | 3.836 | 9.983 | 3.868 | 28.469 | 31.617 | -2.474 | 0.353 |
| Tb927.9.10950 | 198.450 | 61.372 | 224.617 | 415.788 | 309.845 | 300.527 | -2.479 | 2.407 |
| Tb927.2.5630 | 22.326 | 3.836 | 1.664 | 15.794 | 17.545 | 30.951 | -2.482 | 0.354 |
| Tb927.11.4900 | 106.667 | 19.179 | 78.200 | 136.018 | 71.503 | 114.819 | -2.486 | 1.173 |
| Tb927.11.3120 | 305.117 | 38.358 | 244.583 | 262.043 | 185.377 | 197.689 | -2.487 | 1.975 |
| Tb927.9.11520 | 96.744 | 15.343 | 53.243 | 86.381 | 58.592 | 113.821 | -2.491 | 0.992 |
| Tb927.11.930 | 24.806 | 26.850 | 54.906 | 152.456 | 161.543 | 139.780 | -2.494 | 1.325 |
| Tb927.10.12500 | 37.209 | 3.836 | 6.655 | 5.802 | 28.138 | 30.951 | -2.495 | 0.363 |
| Tb927.7.4900 | 7.442 | 3.836 | 28.285 | 26.108 | 23.172 | 15.642 | -2.496 | 0.418 |
| Tb927.10.4440 | 94.264 | 19.179 | 64.889 | 114.422 | 107.585 | 103.837 | -2.502 | 1.324 |
| Tb927.6.4130 | 12.403 | 15.343 | 63.225 | 93.794 | 71.834 | 95.849 | -2.506 | 0.792 |
| Tb927.11.440 | 431.629 | 84.387 | 237.928 | 618.203 | 436.298 | 384.728 | -2.507 | 2.077 |
| Tb927.11.4610 | 37.209 | 11.507 | 54.906 | 63.496 | 57.599 | 75.215 | -2.508 | 0.947 |
| Tb927.9.6250 | 126.512 | 26.850 | 9.983 | 173.406 | 154.260 | 131.127 | -2.510 | 0.727 |
| Tb927.8.7530 | 106.667 | 26.850 | 161.391 | 154.712 | 147.309 | 157.086 | -2.511 | 1.645 |
| Tb927.4.1430 | 39.690 | 46.029 | 1227.906 | 222.398 | 218.480 | 346.455 | -2.511 | 0.652 |
| Tb927.10.14200 | 2.481 | 19.179 | 44.923 | 90.571 | 143.336 | 94.185 | -2.512 | 0.662 |
| Tb927.4.1250 | 14.884 | 7.672 | 124.787 | 4.190 | 96.661 | 30.951 | -2.518 | 0.407 |
| Tb927.2.4410 | 302.636 | 69.044 | 294.498 | 413.210 | 426.037 | 353.111 | -2.525 | 2.988 |
| Tb927.11.4060 | 210.853 | 30.686 | 232.936 | 286.217 | 132.743 | 112.157 | -2.528 | 1.308 |
| Tb927.11.2220 | 57.054 | 7.672 | 6.655 | 52.538 | 55.282 | 25.294 | -2.532 | 0.524 |
| Tb927.8.3440 | 69.457 | 15.343 | 141.425 | 69.943 | 118.509 | 77.877 | -2.533 | 1.042 |
| Tb927.5.710 | 44.651 | 7.672 | 1.664 | 57.372 | 20.524 | 55.579 | -2.536 | 0.440 |
| Tb927.10.6220 | 166.202 | 30.686 | 39.932 | 176.307 | 138.702 | 218.989 | -2.536 | 1.076 |
| Tb927.8.6130 | 52.093 | 19.179 | 8.319 | 129.571 | 95.337 | 109.494 | -2.539 | 0.834 |
| Tb927.7.4770 | 12.403 | 23.015 | 61.562 | 126.670 | 119.502 | 156.420 | -2.544 | 0.970 |
| Tb927.9.2580 | 19.845 | 15.343 | 8.319 | 116.679 | 80.440 | 71.554 | -2.545 | 0.957 |
| Tb927.1.400 | 2.481 | 7.672 | 78.200 | 83.158 | 16.883 | 34.945 | -2.552 | 0.422 |
| Tb927.11.14430 | 71.938 | 30.686 | 306.145 | 133.439 | 206.563 | 201.350 | -2.556 | 1.095 |
| Tb927.8.6470 | 66.977 | 11.507 | 28.285 | 39.000 | 82.096 | 82.870 | -2.563 | 0.810 |
| Tb927.10.12510 | 52.093 | 3.836 | 9.983 | 4.512 | 33.765 | 29.953 | -2.568 | 0.376 |

| | | | | | | | | |
|---|---|---|---|---|---|---|---|---|
| Tb927.6.4070 | 66.977 | 19.179 | 34.940 | 58.984 | 133.736 | 148.766 | -2.569 | 1.022 |
| Tb927.6.1620 | 79.380 | 11.507 | 139.762 | 68.976 | 84.082 | 52.917 | -2.577 | 0.995 |
| Tb927.6.610 | 42.171 | 15.343 | 6.655 | 44.480 | 98.647 | 132.125 | -2.580 | 0.703 |
| Tb927.9.13280 | 138.915 | 26.850 | 71.545 | 201.770 | 161.543 | 120.144 | -2.585 | 1.407 |
| Tb927.11.13120 | 307.597 | 49.865 | 653.885 | 254.952 | 344.603 | 300.527 | -2.589 | 1.921 |
| Tb927.10.4310 | 96.744 | 15.343 | 48.251 | 82.191 | 81.434 | 114.154 | -2.593 | 1.112 |
| Tb927.11.11320 | 52.093 | 42.193 | 214.634 | 298.465 | 235.032 | 231.968 | -2.596 | 1.258 |
| Tb927.7.2080 | 42.171 | 7.672 | 4.991 | 45.769 | 40.717 | 52.917 | -2.599 | 0.572 |
| Tb927.1.700 | 146.357 | 15.343 | 99.830 | 57.695 | 96.992 | 125.136 | -2.604 | 1.119 |
| Tb927.11.12060 | 143.876 | 30.686 | 88.183 | 216.274 | 145.985 | 199.686 | -2.610 | 1.696 |
| Tb927.7.1540 | 17.364 | 19.179 | 347.740 | 152.133 | 94.013 | 106.499 | -2.616 | 0.661 |
| Tb927.10.4750 | 96.744 | 49.865 | 121.460 | 356.804 | 276.080 | 288.879 | -2.623 | 2.461 |
| Tb927.11.2810 | 99.225 | 26.850 | 264.549 | 138.918 | 155.584 | 209.670 | -2.646 | 1.358 |
| Tb927.11.6790 | 478.760 | 115.073 | 357.723 | 760.989 | 694.502 | 728.853 | -2.662 | 3.865 |
| Tb927.10.15640 | 62.016 | 19.179 | 41.596 | 129.571 | 122.481 | 113.155 | -2.666 | 1.459 |
| Tb927.11.10560 | 4.961 | 11.507 | 113.140 | 36.422 | 143.336 | 40.270 | -2.672 | 0.529 |
| Tb927.4.3300 | 168.682 | 26.850 | 71.545 | 136.340 | 200.605 | 177.055 | -2.674 | 1.454 |
| Tb927.7.6930 | 230.698 | 26.850 | 53.243 | 179.853 | 149.626 | 185.375 | -2.676 | 1.161 |
| Tb927.9.14480 | 91.783 | 34.522 | 121.460 | 242.060 | 165.846 | 254.599 | -2.677 | 1.964 |
| Tb927.10.1980 | 22.326 | 19.179 | 14.974 | 102.819 | 159.557 | 105.833 | -2.678 | 1.292 |
| Tb927.3.4710 | 240.621 | 34.522 | 452.561 | 303.300 | 175.115 | 188.037 | -2.686 | 1.733 |
| Tb927.10.11010 | 126.512 | 23.015 | 28.285 | 145.042 | 153.267 | 147.435 | -2.691 | 1.107 |
| Tb927.4.5220 | 255.504 | 76.715 | 387.672 | 488.954 | 566.394 | 444.633 | -2.704 | 3.039 |
| Tb927.6.3040 | 29.767 | 23.015 | 19.966 | 123.447 | 208.880 | 122.141 | -2.719 | 1.418 |
| Tb927.11.164 | 4.961 | 11.507 | 11.647 | 106.687 | 82.427 | 38.273 | -2.720 | 0.827 |
| Tb927.1.1920 | 354.729 | 76.715 | 588.995 | 536.657 | 474.036 | 511.528 | -2.726 | 3.047 |
| Tb927.8.8320 | 215.814 | 34.522 | 136.434 | 339.077 | 177.101 | 174.059 | -2.737 | 1.702 |
| Tb927.8.7280 | 54.574 | 34.522 | 41.596 | 287.506 | 206.563 | 199.020 | -2.743 | 2.049 |
| Tb927.11.11110 | 386.977 | 26.850 | 311.136 | 183.720 | 153.598 | 203.014 | -2.746 | 2.176 |
| Tb927.10.9130 | 4.961 | 19.179 | 6.655 | 94.761 | 132.743 | 160.747 | -2.754 | 1.308 |
| Tb927.4.120 | 4.961 | 7.672 | 118.132 | 10.636 | 80.109 | 64.565 | -2.754 | 0.478 |
| Tb927.11.1010 | 12.403 | 7.672 | 36.604 | 37.066 | 60.910 | 59.573 | -2.775 | 0.753 |
| Tb927.11.4710 | 94.264 | 34.522 | 131.442 | 282.349 | 207.887 | 223.981 | -2.786 | 2.250 |
| Tb927.11.340 | 94.264 | 38.358 | 91.511 | 224.655 | 270.783 | 303.522 | -2.796 | 2.534 |
| Tb927.3.2700 | 257.985 | 15.343 | 53.243 | 153.100 | 53.958 | 113.821 | -2.801 | 0.913 |
| Tb927.1.4160 | 2.481 | 3.836 | 31.613 | 23.529 | 27.145 | 29.953 | -2.809 | 0.455 |
| Tb927.4.1150 | 17.364 | 3.836 | 306.145 | 41.579 | 27.145 | 11.981 | -2.810 | 0.460 |
| Tb927.10.5720 | 47.132 | 7.672 | 33.277 | 29.975 | 69.516 | 62.901 | -2.819 | 0.830 |
| Tb927.8.4810 | 292.714 | 80.551 | 272.868 | 623.038 | 527.994 | 555.126 | -2.820 | 4.118 |
| Tb927.11.14370 | 47.132 | 3.836 | 9.983 | 16.116 | 51.641 | 13.645 | -2.822 | 0.465 |
| Tb927.11.4720 | 27.287 | 7.672 | 1.664 | 117.001 | 11.586 | 34.945 | -2.829 | 0.482 |
| Tb927.5.1860 | 34.729 | 15.343 | 44.923 | 155.357 | 110.233 | 61.570 | -2.829 | 1.183 |
| Tb927.2.4925 | 183.566 | 34.522 | 274.532 | 274.936 | 265.487 | 197.023 | -2.832 | 2.325 |
| Tb927.7.4040 | 148.837 | 11.507 | 202.987 | 49.314 | 87.723 | 111.158 | -2.846 | 1.177 |
| Tb927.10.2650 | 29.767 | 7.672 | 53.243 | 79.612 | 42.041 | 43.931 | -2.847 | 0.853 |
| Tb927.4.5160 | 106.667 | 26.850 | 111.477 | 134.084 | 228.080 | 220.985 | -2.856 | 1.953 |
| Tb927.8.2350 | 133.954 | 26.850 | 11.647 | 164.059 | 215.501 | 207.673 | -2.866 | 0.954 |
| Tb927.4.1310 | 37.209 | 15.343 | 108.149 | 99.918 | 91.033 | 146.436 | -2.874 | 1.187 |
| Tb927.10.10600 | 91.783 | 11.507 | 143.089 | 151.811 | 34.427 | 67.893 | -2.880 | 0.940 |
| Tb927.1.2570 | 267.907 | 19.179 | 264.549 | 87.670 | 213.184 | 126.135 | -2.892 | 1.551 |
| Tb927.4.2190 | 124.031 | 19.179 | 184.685 | 171.472 | 106.261 | 149.764 | -2.893 | 1.707 |
| Tb927.3.1980 | 94.264 | 61.372 | 459.217 | 479.929 | 413.126 | 475.917 | -2.894 | 1.569 |
| Tb927.11.11560 | 74.419 | 11.507 | 33.277 | 68.976 | 99.640 | 88.195 | -2.895 | 1.141 |
| Tb927.2.4840 | 9.922 | 3.836 | 291.170 | 53.505 | 12.579 | 19.636 | -2.897 | 0.448 |
| Tb927.8.4620 | 66.977 | 19.179 | 133.106 | 120.546 | 160.881 | 149.099 | -2.904 | 1.612 |
| Tb927.3.3980 | 76.899 | 42.193 | 174.702 | 265.589 | 304.548 | 377.739 | -2.905 | 2.122 |
| Tb927.5.1650 | 272.869 | 34.522 | 229.608 | 373.565 | 206.563 | 197.023 | -2.908 | 2.149 |
| Tb927.10.5970 | 121.551 | 23.015 | 79.864 | 153.745 | 172.467 | 192.697 | -2.910 | 1.993 |
| Tb927.9.5220 | 210.853 | 19.179 | 78.200 | 149.555 | 101.957 | 182.712 | -2.916 | 1.376 |
| Tb927.11.5260 | 66.977 | 23.015 | 9.983 | 170.183 | 191.336 | 161.413 | -2.921 | 1.141 |
| Tb927.10.12420 | 94.264 | 7.672 | 1.664 | 96.695 | 31.448 | 46.926 | -2.927 | 0.519 |
| Tb927.7.1710 | 7.442 | 3.836 | 68.217 | 8.380 | 53.958 | 25.294 | -2.929 | 0.457 |
| Tb927.9.8040 | 183.566 | 46.029 | 184.685 | 283.961 | 416.768 | 361.764 | -2.944 | 3.119 |
| Tb927.8.4440 | 161.241 | 34.522 | 71.545 | 182.109 | 254.563 | 360.765 | -2.945 | 1.819 |
| Tb927.10.8790 | 22.326 | 11.507 | 68.217 | 81.224 | 117.185 | 67.893 | -2.947 | 1.057 |
| Tb927.10.7360 | 104.186 | 11.507 | 18.302 | 106.042 | 93.020 | 67.560 | -2.949 | 0.920 |
| Tb927.11.13860 | 57.054 | 7.672 | 8.319 | 27.075 | 90.371 | 61.237 | -2.957 | 0.675 |
| Tb927.4.4790 | 218.295 | 69.044 | 474.191 | 529.566 | 487.939 | 594.065 | -2.960 | 2.807 |
| Tb927.8.8140 | 71.938 | 15.343 | 91.511 | 87.670 | 156.578 | 114.154 | -2.961 | 1.516 |
| Tb927.5.4370 | 2.481 | 15.343 | 121.460 | 174.373 | 82.758 | 103.171 | -2.969 | 0.670 |
| Tb927.5.2420 | 168.682 | 15.343 | 29.949 | 154.712 | 95.668 | 114.154 | -2.985 | 1.055 |
| Tb927.11.7100 | 109.147 | 19.179 | 133.106 | 153.745 | 127.447 | 177.055 | -2.994 | 1.983 |
| Tb927.11.2330 | 81.861 | 3.836 | 16.638 | 25.141 | 47.006 | 19.636 | -2.996 | 0.564 |
| Tb927.3.4780 | 104.186 | 19.179 | 148.081 | 170.183 | 133.405 | 155.755 | -2.997 | 1.972 |
| Tb927.8.3190 | 2.481 | 7.672 | 1.664 | 56.083 | 73.158 | 55.246 | -3.003 | 0.910 |
| Tb927.5.4010 | 124.031 | 11.507 | 161.391 | 167.927 | 53.296 | 55.579 | -3.003 | 1.076 |
| Tb927.11.8040 | 19.845 | 3.836 | 43.260 | 23.529 | 36.413 | 32.615 | -3.008 | 0.633 |
| Tb927.11.5280 | 24.806 | 19.179 | 113.140 | 210.795 | 125.792 | 126.800 | -3.010 | 1.214 |
| Tb927.10.4940 | 126.512 | 19.179 | 209.642 | 157.290 | 152.936 | 155.089 | -3.016 | 1.986 |
| Tb927.9.6710 | 448.993 | 46.029 | 429.268 | 400.962 | 383.996 | 331.811 | -3.016 | 3.843 |
| Tb927.8.3050 | 9.922 | 11.507 | 8.319 | 111.844 | 115.530 | 53.915 | -3.027 | 1.138 |

| | | | | | | | | |
|---|---|---|---|---|---|---|---|---|
| Tb927.10.5430 | 116.589 | 11.507 | 1.664 | 78.968 | 97.654 | 105.501 | -3.031 | 0.628 |
| Tb927.3.1230 | 62.016 | 3.836 | 1.664 | 21.918 | 13.572 | 59.240 | -3.041 | 0.439 |
| Tb927.10.4640 | 2.481 | 23.015 | 510.795 | 268.490 | 126.123 | 177.720 | -3.051 | 0.630 |
| Tb927.8.4220 | 81.861 | 15.343 | 128.115 | 167.282 | 99.309 | 118.147 | -3.063 | 1.618 |
| Tb927.4.1350 | 2.481 | 3.836 | 91.511 | 62.852 | 3.972 | 29.953 | -3.072 | 0.417 |
| Tb927.6.5060 | 14.884 | 7.672 | 151.408 | 19.661 | 96.661 | 77.877 | -3.077 | 0.667 |
| Tb927.11.13440 | 17.364 | 3.836 | 36.604 | 42.546 | 47.006 | 7.655 | -3.079 | 0.551 |
| Tb927.3.5380 | 128.992 | 26.850 | 191.340 | 261.721 | 148.302 | 278.229 | -3.095 | 2.145 |
| Tb927.8.600 | 79.380 | 3.836 | 86.519 | 45.447 | 40.717 | 12.647 | -3.102 | 0.659 |
| Tb927.9.14160 | 39.690 | 11.507 | 78.200 | 107.009 | 90.702 | 98.844 | -3.103 | 1.385 |
| Tb927.10.10870 | 17.364 | 15.343 | 106.485 | 107.654 | 135.723 | 153.092 | -3.107 | 1.128 |
| Tb927.8.8215 | 188.527 | 30.686 | 134.770 | 319.416 | 214.839 | 260.923 | -3.111 | 2.696 |
| Tb927.11.9890 | 436.590 | 46.029 | 304.481 | 346.490 | 438.285 | 408.024 | -3.111 | 3.597 |
| Tb927.6.1540 | 54.574 | 7.672 | 89.847 | 40.290 | 74.813 | 84.201 | -3.114 | 1.049 |
| Tb927.10.7150 | 342.326 | 46.029 | 16.638 | 357.771 | 395.251 | 445.632 | -3.118 | 1.037 |
| Tb927.11.6310 | 121.551 | 15.343 | 276.196 | 118.612 | 126.123 | 156.753 | -3.125 | 1.647 |
| Tb927.11.320 | 17.364 | 7.672 | 11.647 | 17.727 | 100.302 | 82.870 | -3.126 | 0.786 |
| Tb927.11.1600 | 22.326 | 23.015 | 151.408 | 211.762 | 201.598 | 190.367 | -3.128 | 1.276 |
| Tb927.10.290 | 121.551 | 42.193 | 332.766 | 322.961 | 423.719 | 361.098 | -3.130 | 2.298 |
| Tb927.9.12400 | 29.767 | 19.179 | 64.889 | 173.084 | 192.991 | 141.777 | -3.142 | 1.819 |
| Tb927.7.5320 | 22.326 | 7.672 | 8.319 | 64.141 | 62.234 | 77.545 | -3.147 | 1.013 |
| Tb927.6.3790 | 136.434 | 7.672 | 109.813 | 84.447 | 64.220 | 57.576 | -3.164 | 1.241 |
| Tb927.3.1290 | 2.481 | 7.672 | 134.770 | 54.794 | 97.985 | 53.915 | -3.167 | 0.624 |
| Tb927.9.3550 | 128.992 | 15.343 | 94.838 | 111.199 | 155.253 | 156.420 | -3.200 | 1.923 |
| Tb927.10.10445 | 64.496 | 7.672 | 1.664 | 61.562 | 79.116 | 71.221 | -3.203 | 0.662 |
| Tb927.10.13970 | 24.806 | 30.686 | 196.332 | 320.383 | 243.639 | 286.549 | -3.208 | 1.356 |
| Tb927.5.3700 | 178.605 | 7.672 | 1.664 | 125.059 | 39.724 | 48.257 | -3.211 | 0.572 |
| Tb927.10.12470 | 81.861 | 7.672 | 16.638 | 39.967 | 80.109 | 94.518 | -3.221 | 0.892 |
| Tb927.11.14240 | 101.706 | 15.343 | 146.417 | 166.315 | 80.109 | 183.045 | -3.222 | 1.639 |
| Tb927.3.4740 | 69.457 | 15.343 | 173.038 | 154.712 | 128.440 | 148.433 | -3.229 | 1.688 |
| Tb927.9.12340 | 47.132 | 11.507 | 81.528 | 121.513 | 116.854 | 86.198 | -3.233 | 1.525 |
| Tb927.7.610 | 24.806 | 23.015 | 73.208 | 244.638 | 201.267 | 204.345 | -3.235 | 1.918 |
| Tb927.10.14800 | 32.248 | 7.672 | 4.991 | 63.496 | 79.778 | 75.548 | -3.249 | 0.917 |
| Tb927.10.5400 | 4.961 | 3.836 | 56.570 | 24.496 | 42.041 | 42.932 | -3.250 | 0.591 |
| Tb927.8.2750 | 66.977 | 11.507 | 13.311 | 109.910 | 143.005 | 75.548 | -3.250 | 1.114 |
| Tb927.11.8260 | 76.899 | 3.836 | 3.328 | 36.422 | 42.372 | 31.284 | -3.258 | 0.556 |
| Tb927.11.7570 | 119.070 | 7.672 | 18.302 | 51.893 | 72.165 | 96.515 | -3.261 | 0.898 |
| Tb927.10.1940 | 2.481 | 3.836 | 41.596 | 43.513 | 60.248 | 7.987 | -3.280 | 0.511 |
| Tb927.4.3320 | 4.961 | 7.672 | 56.570 | 77.356 | 73.489 | 75.881 | -3.300 | 0.856 |
| Tb927.10.9930 | 116.589 | 3.836 | 1.664 | 30.298 | 40.717 | 42.932 | -3.308 | 0.520 |
| Tb927.4.3410 | 2.481 | 3.836 | 4.991 | 38.356 | 48.993 | 26.625 | -3.308 | 0.687 |
| Tb927.11.14595 | 39.690 | 11.507 | 224.617 | 157.290 | 69.185 | 117.482 | -3.317 | 1.119 |
| Tb927.3.2490 | 119.070 | 15.343 | 158.064 | 115.067 | 156.247 | 191.033 | -3.328 | 2.053 |
| Tb927.3.1790 | 44.651 | 3.836 | 4.991 | 4.190 | 69.516 | 41.934 | -3.329 | 0.511 |
| Tb927.10.3850 | 9.922 | 3.836 | 1.664 | 28.042 | 40.717 | 47.925 | -3.342 | 0.662 |
| Tb927.11.740 | 4.961 | 3.836 | 79.864 | 43.190 | 43.034 | 31.284 | -3.352 | 0.610 |
| Tb927.3.4800 | 166.202 | 30.686 | 296.162 | 287.506 | 367.775 | 288.879 | -3.358 | 3.058 |
| Tb927.11.9210 | 39.690 | 3.836 | 8.319 | 34.166 | 58.923 | 24.961 | -3.359 | 0.665 |
| Tb927.7.6990 | 19.845 | 7.672 | 169.711 | 109.588 | 51.310 | 75.548 | -3.361 | 0.901 |
| Tb927.2.2940 | 324.962 | 7.672 | 395.991 | 57.695 | 99.309 | 80.207 | -3.365 | 1.450 |
| Tb927.10.7890 | 39.690 | 3.836 | 89.847 | 46.091 | 33.434 | 40.270 | -3.380 | 0.811 |
| Tb927.7.5770 | 84.341 | 7.672 | 99.830 | 85.414 | 86.399 | 71.221 | -3.401 | 1.433 |
| Tb927.9.10920 | 37.209 | 3.836 | 3.328 | 57.050 | 34.427 | 30.618 | -3.407 | 0.631 |
| Tb927.4.3340 | 2.481 | 3.836 | 119.796 | 39.000 | 43.696 | 39.604 | -3.410 | 0.574 |
| Tb927.10.5520 | 302.636 | 30.686 | 114.804 | 324.895 | 333.679 | 326.819 | -3.420 | 2.614 |
| Tb927.1.800 | 81.861 | 7.672 | 14.974 | 102.174 | 59.254 | 85.532 | -3.424 | 1.017 |
| Tb927.6.1410 | 71.938 | 11.507 | 3.328 | 132.472 | 119.502 | 121.475 | -3.435 | 0.949 |
| Tb927.11.14495 | 14.884 | 7.672 | 4.991 | 109.910 | 73.158 | 67.560 | -3.445 | 1.164 |
| Tb927.9.9280 | 76.899 | 11.507 | 104.821 | 64.463 | 163.529 | 149.099 | -3.449 | 1.551 |
| Tb927.2.6050 | 49.612 | 3.836 | 8.319 | 17.727 | 85.075 | 22.964 | -3.450 | 0.622 |
| Tb927.5.3630 | 166.202 | 23.015 | 174.702 | 238.836 | 257.211 | 260.923 | -3.455 | 3.422 |
| Tb927.1.4400 | 7.442 | 7.672 | 247.911 | 71.877 | 108.578 | 71.887 | -3.455 | 0.774 |
| Tb927.11.13150 | 99.225 | 15.343 | 136.434 | 155.679 | 169.157 | 180.050 | -3.455 | 2.413 |
| Tb927.10.6380 | 183.566 | 38.358 | 169.711 | 433.516 | 386.313 | 445.965 | -3.459 | 4.637 |
| Tb927.11.4150 | 47.132 | 3.836 | 108.149 | 18.050 | 44.027 | 64.898 | -3.464 | 0.764 |
| Tb927.11.10460 | 215.814 | 19.179 | 104.821 | 205.960 | 230.728 | 202.681 | -3.474 | 2.442 |
| Tb927.10.300 | 9.922 | 3.836 | 11.647 | 45.447 | 18.869 | 63.567 | -3.474 | 0.734 |
| Tb927.11.15180 | 238.140 | 15.343 | 183.021 | 196.291 | 169.157 | 147.102 | -3.477 | 2.487 |
| Tb927.11.11620 | 2.481 | 11.507 | 29.949 | 154.067 | 133.074 | 101.174 | -3.492 | 1.188 |
| Tb927.11.14520 | 468.838 | 26.850 | 159.728 | 282.349 | 277.735 | 349.117 | -3.497 | 2.420 |
| Tb927.9.4520 | 52.093 | 3.836 | 38.268 | 83.802 | 12.910 | 34.279 | -3.509 | 0.712 |
| Tb927.2.3880 | 111.628 | 7.672 | 26.621 | 68.976 | 119.502 | 75.881 | -3.522 | 1.138 |
| Tb927.10.7620 | 91.783 | 7.672 | 3.328 | 113.133 | 64.882 | 87.196 | -3.527 | 0.809 |
| Tb927.3.4930 | 59.535 | 3.836 | 149.745 | 56.405 | 47.006 | 29.620 | -3.531 | 0.867 |
| Tb927.2.5480 | 74.419 | 3.836 | 219.625 | 51.571 | 39.724 | 42.267 | -3.537 | 0.893 |
| Tb927.4.840 | 1475.971 | 15.343 | 1.664 | 231.745 | 183.722 | 123.472 | -3.549 | 0.670 |
| Tb927.10.6630 | 2.481 | 7.672 | 51.579 | 79.612 | 103.613 | 87.196 | -3.555 | 0.911 |
| Tb927.6.2490 | 94.264 | 7.672 | 43.260 | 140.852 | 31.779 | 99.510 | -3.564 | 1.107 |
| Tb927.10.5440 | 7.442 | 11.507 | 81.528 | 132.150 | 170.150 | 106.499 | -3.566 | 1.151 |
| Tb927.2.4830 | 382.016 | 42.193 | 272.868 | 621.426 | 416.768 | 477.914 | -3.582 | 4.433 |
| Tb927.10.12230 | 2.481 | 3.836 | 133.106 | 39.000 | 44.027 | 55.246 | -3.587 | 0.616 |

| | | | | | | | | |
|---|---|---|---|---|---|---|---|---|
| Tb927.10.10880 | 116.589 | 7.672 | 6.655 | 100.563 | 91.364 | 85.199 | -3.590 | 0.912 |
| Tb927.10.8940 | 2.481 | 7.672 | 1.664 | 107.976 | 49.986 | 120.477 | -3.597 | 1.199 |
| Tb927.8.2390 | 312.559 | 19.179 | 197.996 | 307.490 | 226.094 | 167.736 | -3.608 | 2.645 |
| Tb927.9.10010 | 62.016 | 11.507 | 79.864 | 198.547 | 125.130 | 98.512 | -3.612 | 1.856 |
| Tb927.3.5320 | 205.892 | 34.522 | 342.749 | 420.945 | 381.347 | 469.927 | -3.619 | 4.102 |
| Tb927.10.12390 | 136.434 | 3.836 | 24.957 | 29.008 | 25.489 | 87.862 | -3.629 | 0.739 |
| Tb927.3.5040 | 104.186 | 19.179 | 109.813 | 292.019 | 205.570 | 214.995 | -3.631 | 3.058 |
| Tb927.7.1770 | 4.961 | 3.836 | 6.655 | 53.182 | 33.765 | 55.579 | -3.631 | 0.859 |
| Tb927.9.12290 | 141.396 | 38.358 | 336.093 | 553.740 | 409.485 | 462.272 | -3.631 | 3.367 |
| Tb927.11.13100 | 109.147 | 3.836 | 31.613 | 50.281 | 24.496 | 70.556 | -3.659 | 0.829 |
| Tb927.11.2840 | 54.574 | 3.836 | 48.251 | 74.777 | 36.744 | 33.947 | -3.660 | 0.917 |
| Tb927.5.3810 | 49.612 | 7.672 | 179.694 | 71.554 | 76.799 | 146.436 | -3.679 | 1.256 |
| Tb927.5.2880 | 7.442 | 3.836 | 63.225 | 58.339 | 55.282 | 34.612 | -3.687 | 0.762 |
| Tb927.9.2220 | 47.132 | 11.507 | 217.962 | 122.158 | 152.605 | 173.061 | -3.697 | 1.545 |
| Tb927.11.6680 | 44.651 | 7.672 | 29.949 | 85.092 | 63.889 | 152.094 | -3.709 | 1.394 |
| Tb927.10.14980 | 243.101 | 26.850 | 356.059 | 380.978 | 312.162 | 360.765 | -3.710 | 4.096 |
| Tb927.8.3690 | 136.434 | 19.179 | 139.762 | 289.762 | 274.093 | 189.036 | -3.710 | 3.162 |
| Tb927.4.1080 | 17.364 | 15.343 | 14.974 | 194.679 | 188.025 | 224.979 | -3.723 | 2.678 |
| Tb927.8.2570 | 4.961 | 7.672 | 222.953 | 63.819 | 67.530 | 174.725 | -3.733 | 0.816 |
| Tb927.11.1360 | 71.938 | 3.836 | 91.511 | 38.356 | 46.675 | 68.559 | -3.738 | 1.015 |
| Tb927.8.1710 | 228.217 | 11.507 | 76.536 | 112.488 | 202.922 | 147.102 | -3.744 | 1.761 |
| Tb927.7.2520 | 62.016 | 7.672 | 188.013 | 51.893 | 129.764 | 127.133 | -3.746 | 1.305 |
| Tb927.2.5800 | 66.977 | 11.507 | 126.451 | 144.398 | 139.033 | 182.712 | -3.755 | 2.126 |
| Tb927.9.8250 | 223.256 | 23.015 | 108.149 | 386.135 | 261.845 | 294.536 | -3.771 | 3.079 |
| Tb927.5.2940 | 372.094 | 3.836 | 93.174 | 44.802 | 76.468 | 36.609 | -3.778 | 0.940 |
| Tb927.7.6230 | 19.845 | 3.836 | 21.630 | 42.546 | 63.889 | 52.917 | -3.792 | 0.998 |
| Tb927.4.2910 | 96.744 | 3.836 | 18.302 | 43.835 | 42.372 | 73.551 | -3.795 | 0.865 |
| Tb927.11.5440 | 491.164 | 19.179 | 116.468 | 308.134 | 265.156 | 226.310 | -3.797 | 2.123 |
| Tb927.6.3230 | 24.806 | 7.672 | 4.991 | 133.439 | 66.868 | 122.807 | -3.811 | 1.273 |
| Tb927.10.7980 | 62.016 | 7.672 | 101.494 | 125.703 | 127.778 | 72.220 | -3.823 | 1.624 |
| Tb927.8.2490 | 54.574 | 3.836 | 1.664 | 30.298 | 33.434 | 99.177 | -3.823 | 0.661 |
| Tb927.11.9110 | 76.899 | 11.507 | 113.140 | 142.142 | 220.797 | 126.800 | -3.826 | 2.178 |
| Tb927.3.2340 | 151.318 | 7.672 | 64.889 | 117.323 | 122.812 | 87.529 | -3.832 | 1.612 |
| Tb927.10.9760 | 49.612 | 7.672 | 1.664 | 86.381 | 169.488 | 72.220 | -3.833 | 0.940 |
| Tb927.7.2060 | 121.551 | 3.836 | 33.277 | 87.992 | 26.813 | 49.921 | -3.840 | 0.890 |
| Tb927.5.2100 | 14.884 | 3.836 | 74.872 | 47.058 | 64.220 | 53.915 | -3.843 | 0.910 |
| Tb927.6.4470 | 34.729 | 11.507 | 326.110 | 152.778 | 180.081 | 163.409 | -3.846 | 1.383 |
| Tb927.11.10300 | 89.302 | 11.507 | 21.630 | 157.935 | 171.474 | 167.736 | -3.848 | 1.760 |
| Tb927.8.5700 | 79.380 | 11.507 | 459.217 | 173.729 | 193.984 | 130.794 | -3.852 | 1.588 |
| Tb927.5.1340 | 19.845 | 3.836 | 3.328 | 22.562 | 77.792 | 65.896 | -3.853 | 0.802 |
| Tb927.6.3820 | 126.512 | 7.672 | 229.608 | 59.306 | 113.213 | 160.081 | -3.853 | 1.544 |
| Tb927.9.11750 | 124.031 | 11.507 | 193.004 | 234.646 | 155.915 | 114.819 | -3.872 | 2.173 |
| Tb927.10.10640 | 12.403 | 3.836 | 4.991 | 29.008 | 56.606 | 84.866 | -3.889 | 0.910 |
| Tb927.11.12425 | 7.442 | 3.836 | 58.234 | 69.943 | 66.868 | 34.612 | -3.897 | 0.848 |
| Tb927.5.2800 | 17.364 | 7.672 | 1068.178 | 81.224 | 187.694 | 75.215 | -3.902 | 0.894 |
| Tb927.10.4010 | 27.287 | 3.836 | 11.647 | 29.975 | 88.054 | 54.914 | -3.910 | 0.938 |
| Tb927.4.180 | 71.938 | 3.836 | 76.536 | 56.405 | 53.296 | 64.898 | -3.923 | 1.152 |
| Tb927.1.3910 | 19.845 | 7.672 | 18.302 | 101.852 | 105.930 | 142.775 | -3.929 | 1.779 |
| Tb927.10.9610 | 39.690 | 7.672 | 527.434 | 162.447 | 108.909 | 79.874 | -3.932 | 1.140 |
| Tb927.10.1240 | 89.302 | 7.672 | 109.813 | 68.976 | 117.516 | 168.402 | -3.947 | 1.691 |
| Tb927.11.6270 | 183.566 | 30.686 | 346.076 | 483.797 | 396.575 | 547.472 | -3.955 | 4.286 |
| Tb927.4.520 | 148.837 | 7.672 | 249.574 | 142.786 | 109.240 | 106.166 | -3.960 | 1.918 |
| Tb927.5.2430 | 94.264 | 11.507 | 4.991 | 146.654 | 227.749 | 164.408 | -3.964 | 1.244 |
| Tb927.10.14350 | 19.845 | 3.836 | 4.991 | 61.885 | 30.124 | 89.193 | -3.977 | 0.916 |
| Tb927.8.3520 | 22.326 | 7.672 | 34.940 | 115.067 | 134.398 | 113.155 | -3.978 | 1.856 |
| Tb927.10.720 | 59.535 | 7.672 | 126.451 | 74.455 | 136.385 | 152.094 | -3.979 | 1.653 |
| Tb927.7.2420 | 29.767 | 7.672 | 29.949 | 113.455 | 133.736 | 117.815 | -3.987 | 1.924 |
| Tb927.10.15740 | 687.133 | 3.836 | 1076.497 | 91.860 | 40.055 | 50.920 | -3.990 | 1.186 |
| Tb927.8.6250 | 29.767 | 3.836 | 76.536 | 62.529 | 34.096 | 89.526 | -4.016 | 1.019 |
| Tb927.1.2640 | 12.403 | 11.507 | 207.979 | 167.282 | 184.715 | 208.672 | -4.022 | 1.313 |
| Tb927.5.1310 | 186.047 | 15.343 | 178.030 | 265.911 | 300.576 | 181.714 | -4.023 | 3.267 |
| Tb927.3.1480 | 19.845 | 11.507 | 158.064 | 145.365 | 157.571 | 259.591 | -4.026 | 1.525 |
| Tb927.11.1880 | 84.341 | 3.836 | 69.881 | 64.786 | 71.172 | 52.251 | -4.032 | 1.201 |
| Tb927.1.3400 | 200.931 | 11.507 | 219.625 | 148.588 | 231.390 | 190.700 | -4.047 | 2.812 |
| Tb927.11.11135 | 106.667 | 3.836 | 1.664 | 64.786 | 49.324 | 77.212 | -4.055 | 0.733 |
| Tb927.11.890 | 71.938 | 7.672 | 1.664 | 117.968 | 140.688 | 131.460 | -4.083 | 1.042 |
| Tb927.11.8170 | 24.806 | 11.507 | 64.889 | 169.538 | 206.232 | 211.334 | -4.088 | 2.346 |
| Tb927.9.13110 | 12.403 | 11.507 | 3.328 | 210.473 | 166.508 | 211.334 | -4.091 | 2.328 |
| Tb927.11.2820 | 34.729 | 11.507 | 11.647 | 257.853 | 161.212 | 169.733 | -4.092 | 2.170 |
| Tb927.6.1710 | 3785.432 | 15.343 | 49.915 | 213.051 | 272.769 | 304.188 | -4.101 | 1.146 |
| Tb927.3.1610 | 2.481 | 7.672 | 66.553 | 108.943 | 160.219 | 128.132 | -4.110 | 1.148 |
| Tb927.3.2080 | 2.481 | 3.836 | 41.596 | 20.951 | 70.510 | 110.493 | -4.133 | 0.802 |
| Tb927.8.8340 | 176.124 | 3.836 | 108.149 | 78.645 | 53.627 | 70.888 | -4.142 | 1.257 |
| Tb927.8.4380 | 7.442 | 11.507 | 48.251 | 232.712 | 192.329 | 191.698 | -4.159 | 1.911 |
| Tb927.7.5910 | 195.969 | 7.672 | 63.225 | 126.026 | 150.288 | 139.447 | -4.175 | 1.830 |
| Tb927.5.3780 | 104.186 | 3.836 | 113.140 | 81.868 | 55.282 | 71.221 | -4.179 | 1.292 |
| Tb927.5.3895 | 409.303 | 15.343 | 166.383 | 209.828 | 284.686 | 344.125 | -4.187 | 2.904 |
| Tb927.7.2110 | 37.209 | 7.672 | 136.434 | 188.233 | 130.757 | 106.166 | -4.207 | 1.691 |
| Tb927.6.2540 | 99.225 | 7.672 | 146.417 | 110.232 | 153.929 | 162.744 | -4.213 | 2.163 |
| Tb927.3.760 | 71.938 | 3.836 | 79.864 | 87.992 | 64.551 | 62.901 | -4.227 | 1.300 |
| Tb927.7.5795 | 62.016 | 3.836 | 38.268 | 71.554 | 58.923 | 87.529 | -4.244 | 1.261 |

| | | | | | | | | |
|---|---|---|---|---|---|---|---|---|
| Tb927.5.3970 | 528.373 | 7.672 | 39.932 | 134.728 | 129.764 | 172.062 | -4.246 | 1.331 |
| Tb927.11.15010 | 213.334 | 15.343 | 304.481 | 286.539 | 297.266 | 290.543 | -4.248 | 4.052 |
| Tb927.4.2970 | 39.690 | 3.836 | 78.200 | 81.224 | 68.854 | 68.559 | -4.248 | 1.261 |
| Tb927.1.610 | 114.109 | 7.672 | 106.485 | 131.505 | 120.164 | 186.706 | -4.252 | 2.239 |
| Tb927.3.4590 | 136.434 | 7.672 | 143.089 | 119.579 | 136.716 | 194.028 | -4.290 | 2.291 |
| Tb927.10.7030 | 66.977 | 3.836 | 114.804 | 15.149 | 92.027 | 123.472 | -4.325 | 1.036 |
| Tb927.10.7050 | 101.706 | 7.672 | 194.668 | 158.580 | 124.137 | 180.050 | -4.330 | 2.211 |
| Tb927.7.570 | 156.279 | 3.836 | 21.630 | 79.612 | 89.709 | 62.235 | -4.331 | 1.083 |
| Tb927.6.680 | 74.419 | 3.836 | 148.081 | 65.108 | 80.771 | 89.526 | -4.354 | 1.341 |
| Tb927.5.3120 | 49.612 | 7.672 | 1.664 | 177.919 | 148.964 | 148.100 | -4.367 | 1.276 |
| Tb927.10.10820 | 19.845 | 3.836 | 8.319 | 85.092 | 95.668 | 57.576 | -4.372 | 1.244 |
| Tb927.3.3370 | 49.612 | 3.836 | 39.932 | 51.893 | 84.082 | 102.505 | -4.373 | 1.306 |
| Tb927.4.2830 | 168.682 | 3.836 | 124.787 | 36.099 | 101.957 | 100.841 | -4.376 | 1.271 |
| Tb927.9.10650 | 74.419 | 3.836 | 89.847 | 78.968 | 67.199 | 95.849 | -4.394 | 1.407 |
| Tb927.10.7780 | 19.845 | 3.836 | 9.983 | 125.381 | 49.324 | 70.223 | -4.412 | 1.215 |
| Tb927.7.2640 | 124.031 | 3.836 | 4.991 | 122.158 | 76.799 | 47.925 | -4.423 | 0.927 |
| Tb927.10.13870 | 151.318 | 3.836 | 18.302 | 77.034 | 117.516 | 52.584 | -4.425 | 1.075 |
| Tb927.4.1300 | 86.822 | 3.836 | 23.294 | 78.001 | 75.806 | 93.519 | -4.426 | 1.242 |
| Tb927.10.13480 | 2.481 | 3.836 | 1.664 | 58.984 | 76.799 | 113.488 | -4.437 | 1.249 |
| Tb927.11.3705 | 69.457 | 3.836 | 16.638 | 77.034 | 119.171 | 55.912 | -4.453 | 1.186 |
| Tb927.11.17000 | 74.419 | 11.507 | 292.834 | 329.407 | 230.397 | 199.020 | -4.458 | 2.384 |
| Tb927.6.4220 | 89.302 | 7.672 | 148.081 | 165.993 | 133.074 | 211.001 | -4.470 | 2.399 |
| Tb927.7.6830 | 4.961 | 3.836 | 134.770 | 105.075 | 67.861 | 83.535 | -4.478 | 0.972 |
| Tb927.11.485 | 295.194 | 7.672 | 4.991 | 189.522 | 182.067 | 144.106 | -4.486 | 1.152 |
| Tb927.11.5060 | 34.729 | 7.672 | 23.294 | 209.828 | 187.032 | 119.811 | -4.489 | 2.310 |
| Tb927.10.650 | 7.442 | 7.672 | 194.668 | 221.431 | 131.419 | 167.070 | -4.498 | 1.296 |
| Tb927.7.6730 | 91.783 | 7.672 | 118.132 | 189.844 | 177.101 | 155.422 | -4.504 | 2.645 |
| Tb927.9.8330 | 71.938 | 3.836 | 51.579 | 51.571 | 95.006 | 115.152 | -4.507 | 1.368 |
| Tb927.7.1650 | 52.093 | 3.836 | 73.208 | 53.505 | 131.419 | 77.877 | -4.513 | 1.350 |
| Tb927.7.5230 | 297.675 | 15.343 | 121.460 | 342.945 | 324.079 | 384.728 | -4.514 | 3.646 |
| Tb927.9.14220 | 334.884 | 11.507 | 296.162 | 285.250 | 276.742 | 231.635 | -4.523 | 3.913 |
| Tb927.10.13810 | 1168.374 | 30.686 | 960.029 | 719.410 | 651.137 | 785.430 | -4.550 | 7.923 |
| Tb927.8.7250 | 52.093 | 3.836 | 4.991 | 62.852 | 124.468 | 90.191 | -4.592 | 1.122 |
| Tb927.9.14120 | 12.403 | 3.836 | 212.970 | 84.769 | 100.964 | 96.515 | -4.616 | 1.095 |
| Tb927.10.4290 | 62.016 | 7.672 | 449.234 | 170.183 | 183.391 | 213.664 | -4.623 | 1.819 |
| Tb927.4.580 | 49.612 | 3.836 | 46.587 | 86.703 | 99.971 | 100.841 | -4.643 | 1.579 |
| Tb927.9.7540 | 91.783 | 3.836 | 14.974 | 85.092 | 123.474 | 79.874 | -4.648 | 1.248 |
| Tb927.10.3100 | 62.016 | 3.836 | 56.570 | 159.869 | 60.579 | 69.890 | -4.657 | 1.400 |
| Tb927.8.5350 | 47.132 | 3.836 | 221.289 | 60.918 | 84.413 | 145.771 | -4.661 | 1.280 |
| Tb927.11.12440 | 84.341 | 11.507 | 455.889 | 300.721 | 237.349 | 340.797 | -4.670 | 2.423 |
| Tb927.8.5290 | 49.612 | 3.836 | 34.940 | 70.587 | 89.378 | 134.122 | -4.676 | 1.494 |
| Tb927.11.3480 | 131.473 | 3.836 | 183.021 | 103.464 | 81.434 | 113.488 | -4.697 | 1.641 |
| Tb927.4.3790 | 9.922 | 3.836 | 191.340 | 70.265 | 150.288 | 80.540 | -4.710 | 1.089 |
| Tb927.7.1300 | 79.380 | 3.836 | 143.089 | 106.687 | 99.640 | 103.171 | -4.749 | 1.638 |
| Tb927.11.16070 | 9.922 | 7.672 | 136.434 | 254.308 | 182.729 | 189.036 | -4.766 | 1.666 |
| Tb927.10.6680 | 19.845 | 3.836 | 24.957 | 88.637 | 67.530 | 158.750 | -4.774 | 1.487 |
| Tb927.11.9760 | 101.706 | 3.836 | 123.123 | 102.819 | 116.192 | 97.513 | -4.782 | 1.721 |
| Tb927.10.10630 | 94.264 | 3.836 | 171.374 | 94.116 | 146.316 | 78.543 | -4.793 | 1.592 |
| Tb927.4.4530 | 111.628 | 3.836 | 14.974 | 130.860 | 101.626 | 88.527 | -4.802 | 1.292 |
| Tb927.9.9820 | 128.992 | 3.836 | 4.991 | 133.439 | 84.744 | 104.169 | -4.808 | 1.104 |
| Tb927.7.3540 | 71.938 | 3.836 | 183.021 | 106.042 | 102.951 | 115.485 | -4.817 | 1.601 |
| Tb927.5.1060 | 106.667 | 3.836 | 166.383 | 61.240 | 114.206 | 149.099 | -4.818 | 1.576 |
| Tb927.4.1840 | 34.729 | 3.836 | 21.630 | 147.621 | 109.240 | 67.893 | -4.819 | 1.541 |
| Tb927.11.16490 | 136.434 | 3.836 | 114.804 | 126.670 | 123.143 | 77.212 | -4.829 | 1.697 |
| Tb927.3.2130 | 220.776 | 3.836 | 128.115 | 114.745 | 97.654 | 119.479 | -4.850 | 1.733 |
| Tb927.6.3020 | 297.675 | 15.343 | 412.630 | 518.929 | 437.292 | 378.404 | -4.858 | 5.341 |
| Tb927.11.9520 | 7.442 | 3.836 | 123.123 | 161.481 | 108.247 | 68.226 | -4.876 | 1.178 |
| Tb927.10.9420 | 22.326 | 3.836 | 194.668 | 97.017 | 72.165 | 174.725 | -4.901 | 1.280 |
| Tb927.3.740 | 94.264 | 3.836 | 119.796 | 111.844 | 108.247 | 126.800 | -4.914 | 1.819 |
| Tb927.10.8210 | 2.481 | 3.836 | 193.004 | 116.034 | 124.137 | 110.493 | -4.929 | 1.058 |
| Tb927.4.2940 | 255.504 | 3.836 | 332.766 | 134.084 | 120.164 | 96.848 | -4.931 | 1.860 |
| Tb927.3.5140 | 17.364 | 3.836 | 159.728 | 44.802 | 144.991 | 163.409 | -4.940 | 1.242 |
| Tb927.10.8300 | 7.442 | 3.836 | 46.587 | 129.571 | 121.488 | 108.163 | -4.964 | 1.464 |
| Tb927.5.1145 | 200.931 | 3.836 | 169.711 | 93.149 | 194.646 | 74.549 | -4.977 | 1.677 |
| Tb927.11.7010 | 191.008 | 11.507 | 257.893 | 322.961 | 384.327 | 393.048 | -4.994 | 4.714 |
| Tb927.2.5230 | 22.326 | 3.836 | 84.855 | 107.009 | 123.143 | 140.113 | -5.008 | 1.592 |
| Tb927.3.5430 | 24.806 | 3.836 | 302.817 | 71.232 | 150.288 | 150.430 | -5.014 | 1.294 |
| Tb927.2.4460 | 17.364 | 7.672 | 352.732 | 282.994 | 206.232 | 265.915 | -5.036 | 1.713 |
| Tb927.10.10090 | 96.744 | 3.836 | 159.728 | 183.720 | 85.737 | 112.157 | -5.052 | 1.750 |
| Tb927.7.220 | 176.124 | 3.836 | 111.477 | 119.579 | 100.633 | 162.744 | -5.057 | 1.848 |
| Tb927.9.10580 | 124.031 | 7.672 | 287.842 | 323.928 | 252.907 | 192.364 | -5.063 | 2.931 |
| Tb927.10.2370 | 238.140 | 15.343 | 415.957 | 516.673 | 490.919 | 536.489 | -5.068 | 5.626 |
| Tb927.11.4970 | 166.202 | 3.836 | 257.893 | 68.009 | 140.026 | 178.719 | -5.071 | 1.743 |
| Tb927.6.3980 | 250.543 | 7.672 | 560.710 | 214.985 | 276.742 | 286.549 | -5.080 | 3.125 |
| Tb927.8.1060 | 27.287 | 3.836 | 28.285 | 119.257 | 99.640 | 174.392 | -5.095 | 1.823 |
| Tb927.10.15160 | 71.938 | 3.836 | 1.664 | 192.423 | 73.489 | 132.125 | -5.112 | 1.165 |
| Tb927.6.5050 | 215.814 | 3.836 | 38.268 | 141.819 | 152.936 | 107.830 | -5.129 | 1.562 |
| Tb927.8.1040 | 111.628 | 3.836 | 71.545 | 164.381 | 131.419 | 115.818 | -5.161 | 1.931 |
| Tb927.10.12250 | 124.031 | 3.836 | 104.821 | 111.199 | 128.109 | 175.058 | -5.170 | 1.966 |
| Tb927.11.4270 | 153.799 | 7.672 | 78.200 | 256.242 | 345.265 | 242.285 | -5.196 | 3.294 |
| Tb927.9.13510 | 248.062 | 3.836 | 302.817 | 220.142 | 101.626 | 101.174 | -5.200 | 1.892 |

| | | | | | | | | |
|---|---|---|---|---|---|---|---|---|
| Tb927.3.3410 | 220.776 | 3.836 | 41.596 | 103.464 | 151.281 | 168.734 | -5.202 | 1.612 |
| Tb927.2.4060 | 114.109 | 3.836 | 336.093 | 168.571 | 135.392 | 132.125 | -5.244 | 1.866 |
| Tb927.8.2740 | 42.171 | 3.836 | 131.442 | 201.448 | 100.633 | 142.442 | -5.272 | 1.771 |
| Tb927.8.1670 | 29.767 | 3.836 | 18.302 | 150.522 | 150.288 | 152.760 | -5.301 | 2.042 |
| Tb927.1.5000 | 86.822 | 3.836 | 211.306 | 135.373 | 151.612 | 174.725 | -5.326 | 1.975 |
| Tb927.7.7180 | 404.342 | 7.672 | 367.706 | 366.151 | 280.052 | 284.885 | -5.338 | 4.067 |
| Tb927.10.2940 | 329.923 | 3.836 | 24.957 | 171.472 | 161.212 | 153.758 | -5.402 | 1.525 |
| Tb927.8.2140 | 69.457 | 3.836 | 114.804 | 79.612 | 205.239 | 204.012 | -5.409 | 1.917 |
| Tb927.8.6970 | 119.070 | 3.836 | 397.655 | 146.332 | 157.902 | 194.361 | -5.437 | 1.962 |
| Tb927.8.580 | 133.954 | 3.836 | 169.711 | 170.828 | 206.232 | 137.117 | -5.482 | 2.250 |
| Tb927.10.4070 | 32.248 | 3.836 | 184.685 | 216.919 | 143.998 | 154.756 | -5.486 | 1.784 |
| Tb927.11.9860 | 9.922 | 3.836 | 66.553 | 179.530 | 216.494 | 139.447 | -5.540 | 1.803 |
| Tb927.10.15040 | 57.054 | 3.836 | 99.830 | 152.133 | 169.157 | 214.329 | -5.541 | 2.221 |
| Tb927.10.11870 | 86.822 | 3.836 | 113.140 | 234.324 | 173.129 | 131.127 | -5.549 | 2.230 |
| Tb927.3.5170 | 126.512 | 3.836 | 136.434 | 210.795 | 177.432 | 190.034 | -5.651 | 2.468 |
| Tb927.7.1660 | 104.186 | 3.836 | 166.383 | 222.398 | 204.908 | 226.643 | -5.829 | 2.571 |
| Tb927.11.11500 | 191.008 | 3.836 | 242.919 | 307.490 | 147.640 | 207.340 | -5.847 | 2.468 |
| Tb927.8.5270 | 230.698 | 3.836 | 316.127 | 308.134 | 223.446 | 216.992 | -6.024 | 2.780 |
| Tb927.6.3730 | 625.117 | 3.836 | 304.481 | 254.952 | 247.611 | 312.508 | -6.146 | 2.807 |
