## Supplementary material for "Forward genetic analysis of anti-trypanosomal nitroaromatic drugs reveals novel genes and pathways of survival": List of all analyzable ORFs from NIF+Dox TbIEL screening

| GENE ID | NIF-Dox-R1 | NIF-Dox-R2 | NIF-Dox-R3 | TbIEL_R1_2024 | TbIEL_R2_2024 | TbIEL_R3_2024 | log2FC | -log10(pAdj) |
| --- | --- | --- | --- | --- | --- | --- | --- | --- |
| Tb927.3.1690 | 37626.5422 | 42791.6622 | 39473.0452 | 123.7230 | 95.5809 | 146.1380 | 8.3560 | 147.0385 |
| Tb927.8.7760 | 7460.9832 | 7223.0748 | 8044.1134 | 206.0582 | 219.1147 | 209.4735 | 5.1625 | 103.4979 |
| Tb927.11.6960 | 13371.8022 | 11065.5608 | 14284.4660 | 199.4538 | 184.8499 | 161.2179 | 6.1502 | 96.8517 |
| Tb927.10.12170 | 35889.3859 | 26919.8729 | 27302.9986 | 453.9445 | 429.6632 | 465.8319 | 6.0612 | 96.1778 |
| Tb927.7.7240 | 8665.2120 | 16436.0530 | 14727.1543 | 18.0521 | 22.5427 | 25.7729 | 9.2249 | 95.7222 |
| Tb927.8.840 | 12560.2566 | 8666.1917 | 10962.3617 | 132.0886 | 122.6321 | 125.0261 | 6.4056 | 94.5992 |
| Tb927.8.1550 | 9577.7333 | 10304.0545 | 14793.1693 | 48.8728 | 60.4143 | 66.6257 | 7.6211 | 92.5471 |
| Tb927.2.6130 | 29965.4775 | 35953.0857 | 41204.9663 | 246.1251 | 230.3861 | 333.9513 | 7.0454 | 91.8547 |
| Tb927.5.2510 | 17257.4972 | 16483.4911 | 13667.0322 | 352.6766 | 348.9605 | 299.1304 | 5.5664 | 86.9286 |
| Tb927.11.2830 | 10411.7179 | 9827.1768 | 11575.9122 | 255.3713 | 228.1318 | 289.2599 | 5.3628 | 82.7894 |
| Tb927.5.2080 | 10211.6364 | 13447.4527 | 9447.9015 | 176.9987 | 145.1748 | 166.9756 | 6.0804 | 78.9908 |
| Tb927.11.13610 | 9207.4890 | 6676.2883 | 9325.5797 | 106.5515 | 79.8010 | 104.7368 | 6.4355 | 77.7352 |
| Tb927.4.660 | 15696.1135 | 14096.6057 | 12968.0506 | 433.2506 | 388.6356 | 346.0152 | 5.1947 | 77.6869 |
| Tb927.8.2890 | 14781.7223 | 19646.8633 | 11993.3596 | 139.5736 | 151.0359 | 175.2010 | 6.6381 | 74.9216 |
| Tb927.2.5440 | 5142.2816 | 6169.4496 | 6673.3328 | 140.8945 | 160.9546 | 164.5080 | 5.2687 | 73.9837 |
| Tb927.11.15870 | 8590.4152 | 8406.5305 | 11812.7893 | 145.2975 | 167.7174 | 131.6064 | 6.0187 | 72.7074 |
| Tb927.10.1990 | 12859.4439 | 13964.2784 | 12843.7872 | 169.5137 | 143.3714 | 231.1338 | 6.1866 | 72.6374 |
| Tb927.9.13630 | 7232.8529 | 7997.0648 | 9766.3265 | 126.3648 | 96.4826 | 137.6384 | 6.1143 | 72.5343 |
| Tb927.11.1750 | 13558.7942 | 15117.7732 | 9513.9165 | 110.9544 | 142.9205 | 146.6863 | 6.5744 | 71.6962 |
| Tb927.1.4830 | 46207.6078 | 38829.3326 | 50377.1584 | 1418.1914 | 1407.5641 | 1613.5495 | 4.9308 | 69.6721 |
| Tb927.10.15690 | 18768.3930 | 25184.6372 | 17515.3144 | 446.0192 | 435.5243 | 384.6746 | 5.6014 | 69.2196 |
| Tb927.10.9330 | 13584.9731 | 10728.5006 | 10469.1913 | 316.5724 | 304.7769 | 359.9984 | 5.1471 | 68.7621 |
| Tb927.11.3400 | 6329.6812 | 5797.4351 | 6949.0422 | 315.2515 | 328.6721 | 302.1464 | 4.3340 | 65.0847 |
| Tb927.5.3280 | 55405.7472 | 51200.6895 | 37414.9327 | 1081.8057 | 975.6466 | 1155.3947 | 5.4862 | 64.3893 |
| Tb927.6.4650 | 33424.8306 | 46257.1402 | 25023.5419 | 405.0717 | 352.1165 | 382.2070 | 6.5219 | 63.8920 |
| Tb927.4.2870 | 15755.9509 | 16758.1327 | 12900.0941 | 317.0127 | 204.6874 | 257.4551 | 5.8650 | 63.7517 |
| Tb927.2.2440 | 17814.7335 | 19861.5831 | 27005.9314 | 428.4074 | 350.7639 | 428.8176 | 5.7425 | 63.2743 |
| Tb927.6.2750 | 38385.7299 | 28720.0239 | 29264.0304 | 1057.1492 | 1053.1934 | 1151.5561 | 4.8847 | 62.5310 |
| Tb927.4.610 | 10914.7265 | 5947.2396 | 10166.2993 | 34.3430 | 31.1089 | 53.1909 | 7.8271 | 62.4011 |
| Tb927.2.5660 | 30317.0226 | 16226.3267 | 32335.6663 | 113.5962 | 60.8652 | 97.8823 | 8.1776 | 61.4495 |
| Tb927.10.13900 | 12646.2730 | 11529.9548 | 13645.6745 | 267.2593 | 198.3755 | 159.2986 | 5.9204 | 60.8764 |
| Tb927.10.6540 | 12730.4194 | 16161.4114 | 10209.0148 | 199.0135 | 133.0017 | 147.5089 | 6.3497 | 60.7882 |
| Tb927.8.2650 | 11765.5404 | 12865.7118 | 18074.4996 | 223.2298 | 284.0376 | 271.9866 | 5.7761 | 59.9320 |
| Tb927.11.14120 | 59592.4994 | 63666.9226 | 41942.7803 | 320.5350 | 146.0765 | 282.4054 | 7.7847 | 59.9212 |
| Tb927.5.2850 | 53416.1517 | 46609.1808 | 62807.3815 | 1396.1766 | 1045.0780 | 957.7109 | 5.5823 | 59.7657 |
| Tb927.5.3490 | 6619.5189 | 7145.6758 | 7593.6586 | 395.3852 | 359.3301 | 324.6292 | 4.3070 | 59.7353 |
| Tb927.11.14190 | 20036.1992 | 16416.0791 | 26011.8242 | 365.4452 | 439.5820 | 345.1927 | 5.7633 | 59.7353 |
| Tb927.11.9620 | 5770.5750 | 5839.8797 | 5665.6343 | 414.7582 | 419.2936 | 449.6553 | 3.7501 | 59.5591 |
| Tb927.4.5060 | 2896.5070 | 4122.1211 | 3650.2373 | 85.8576 | 102.7946 | 96.7856 | 5.2237 | 59.5176 |
| Tb927.10.2050 | 9214.9687 | 7565.1285 | 8801.3435 | 125.9245 | 182.1447 | 199.3289 | 5.6549 | 58.5015 |
| Tb927.4.740 | 3399.5156 | 3398.0659 | 3358.9950 | 205.1776 | 210.5485 | 177.3945 | 4.0989 | 58.3898 |
| Tb927.10.13450 | 33804.4245 | 19439.6337 | 25301.1929 | 459.6684 | 396.7509 | 370.9656 | 6.0001 | 57.5181 |
| Tb927.11.16615 | 11428.9547 | 13180.3013 | 13381.6147 | 663.0848 | 629.8421 | 748.7857 | 4.2175 | 57.2580 |
| Tb927.10.2690 | 10634.2384 | 16191.3723 | 19509.3536 | 234.2371 | 243.4608 | 253.8907 | 5.9848 | 54.9765 |
| Tb927.2.5890 | 6671.8767 | 6656.3143 | 9799.3339 | 127.6857 | 139.3137 | 174.3785 | 5.7104 | 54.5856 |
| Tb927.7.7330 | 8511.8785 | 8718.6233 | 5308.3771 | 97.7456 | 59.5126 | 76.4962 | 6.5913 | 54.5007 |
| Tb927.5.3040 | 29110.9238 | 16446.0400 | 34253.9825 | 284.8711 | 235.3454 | 230.8596 | 6.7317 | 53.7734 |
| Tb927.11.470 | 2782.4418 | 4589.0119 | 2825.0507 | 29.4998 | 35.6174 | 21.3860 | 6.8863 | 53.6299 |
| Tb927.6.430 | 8107.9757 | 5982.1940 | 6156.8631 | 226.3118 | 215.5079 | 173.8301 | 5.0404 | 53.3589 |
| Tb927.11.9360 | 11599.1174 | 12408.8081 | 7539.2934 | 240.4013 | 236.6980 | 256.9067 | 5.4253 | 51.8871 |
| Tb927.11.6240 | 7173.0154 | 4990.9874 | 6999.5242 | 74.8502 | 110.9099 | 122.5585 | 5.9565 | 51.4578 |
| Tb927.8.6880 | 2468.2952 | 3857.4665 | 3366.7615 | 39.6266 | 55.4550 | 60.3196 | 5.9604 | 51.4094 |
| Tb927.7.2310 | 6926.1859 | 9467.6459 | 11115.7493 | 246.5654 | 270.9629 | 235.7948 | 5.1908 | 50.9677 |
| Tb927.11.10050 | 11365.3774 | 12773.3324 | 16142.5921 | 29.4998 | 10.3696 | 7.4029 | 9.7436 | 50.0833 |
| Tb927.4.4310 | 14357.2503 | 12546.1289 | 12199.1708 | 309.5276 | 484.6673 | 418.9471 | 5.0104 | 49.3830 |
| Tb927.4.4320 | 8208.9514 | 12785.8161 | 17482.3069 | 14.0895 | 9.4679 | 31.2565 | 9.4440 | 49.3450 |
| Tb927.10.4600 | 2126.0997 | 2978.6133 | 3056.1030 | 31.7013 | 44.1836 | 23.5795 | 6.3640 | 49.0825 |
| Tb927.5.2630 | 22784.9824 | 13474.9169 | 19458.8716 | 58.9996 | 39.2242 | 108.0269 | 8.0743 | 48.5090 |
| Tb927.5.3290 | 10746.4336 | 12933.1239 | 15313.5223 | 548.1677 | 518.0305 | 613.3407 | 4.5369 | 48.2621 |
| Tb927.10.11130 | 8889.6025 | 17314.9062 | 14579.5916 | 110.0738 | 71.2348 | 133.2515 | 7.0171 | 48.0692 |
| Tb927.11.13500 | 12971.6392 | 9517.5807 | 10616.7541 | 309.5276 | 422.4496 | 418.9471 | 4.8460 | 47.1878 |
| Tb927.11.9160 | 23465.6335 | 13996.7360 | 19431.6890 | 161.5884 | 79.8010 | 174.1043 | 7.0964 | 46.5979 |
| Tb927.7.7510 | 6875.6980 | 10593.6766 | 9855.6408 | 225.8715 | 251.5762 | 300.7755 | 5.1333 | 46.1803 |
| Tb927.11.4470 | 10652.9376 | 22565.5548 | 17662.8771 | 0.8806 | 4.5085 | 9.5963 | 11.6998 | 45.8568 |
| Tb927.4.4500 | 13996.3556 | 15359.9572 | 24606.0945 | 414.7582 | 368.7980 | 351.2246 | 5.5716 | 45.7734 |
| Tb927.11.360 | 9940.4979 | 11579.8897 | 9537.2158 | 144.4169 | 272.3154 | 194.1195 | 5.6682 | 45.7604 |
| Tb927.4.4630 | 18136.3598 | 15155.2243 | 19328.7833 | 426.6462 | 377.3642 | 613.8891 | 5.2132 | 45.4629 |
| Tb927.4.2030 | 4807.5658 | 4326.8540 | 2912.4234 | 33.0222 | 48.6922 | 64.7065 | 6.3588 | 43.0640 |
| Tb927.2.2120 | 2580.4904 | 2182.1526 | 2195.9672 | 75.7308 | 108.2048 | 71.2868 | 4.7711 | 41.8022 |
| Tb927.1.2420 | 56056.4795 | 54012.0210 | 60780.3348 | 197.6926 | 93.7775 | 356.4340 | 8.0417 | 41.1732 |
| Tb927.11.5360 | 18633.7587 | 13085.4252 | 11519.6054 | 113.1559 | 37.4208 | 59.4971 | 7.6859 | 40.9800 |
| Tb927.10.8560 | 6851.3891 | 8111.9150 | 10977.8946 | 17.6118 | 3.1560 | 16.1766 | 9.4490 | 40.8875 |
| Tb927.6.3290 | 16889.1228 | 20071.3094 | 29297.0378 | 109.1933 | 77.9976 | 30.4340 | 8.2526 | 40.6099 |
| Tb927.10.1660 | 4454.1509 | 6469.0587 | 5164.6975 | 169.9540 | 224.0741 | 232.5047 | 4.6818 | 40.5333 |

| | | | | | | | | |
|---|---|---|---|---|---|---|---|---|
| Tb927.10.1070 | 6896.2671 | 6149.4757 | 6904.3851 | 215.3044 | 231.2878 | 337.5156 | 4.6681 | 40.3926 |
| Tb927.9.2310 | 4371.8743 | 4546.5673 | 7300.4747 | 18.4924 | 23.8952 | 48.5299 | 7.4716 | 39.9568 |
| Tb927.11.8060 | 2905.8566 | 4678.8946 | 3353.1701 | 81.8949 | 43.7328 | 58.9487 | 5.8890 | 39.5605 |
| Tb927.7.2780 | 18822.6207 | 14441.1561 | 10065.3353 | 381.7361 | 403.5137 | 439.7848 | 5.1443 | 39.2379 |
| Tb927.6.1760 | 13177.3304 | 17379.8215 | 29665.9448 | 88.0591 | 25.2478 | 46.3364 | 8.5598 | 39.1059 |
| Tb927.11.10590 | 17233.1882 | 27014.7491 | 32636.6167 | 636.6671 | 711.4466 | 541.5056 | 5.3467 | 38.7415 |
| Tb927.10.3540 | 13369.9322 | 9045.6965 | 10962.3617 | 619.9359 | 484.6673 | 539.8605 | 4.3433 | 38.4890 |
| Tb927.7.4830 | 4794.4764 | 2911.2012 | 4731.7172 | 141.3348 | 148.7816 | 123.1068 | 4.9125 | 38.1776 |
| Tb927.10.4130 | 6211.8762 | 7050.7996 | 5749.1238 | 536.7201 | 479.7079 | 421.1405 | 3.7255 | 37.8585 |
| Tb927.11.720 | 8380.9841 | 6484.0391 | 5947.1686 | 383.9376 | 284.9393 | 349.5795 | 4.3529 | 37.7781 |
| Tb927.10.2630 | 8384.7239 | 13412.4984 | 10362.4025 | 460.9892 | 391.3407 | 492.4273 | 4.5795 | 37.7781 |
| Tb927.8.4695 | 3444.3937 | 4314.3703 | 7529.5853 | 83.6561 | 62.6686 | 77.3188 | 6.0948 | 37.7781 |
| Tb927.9.4850 | 3685.6135 | 4261.9387 | 5250.1286 | 156.7452 | 141.5679 | 209.7477 | 4.6979 | 37.7522 |
| Tb927.10.11150 | 5390.9811 | 6449.0847 | 4042.4437 | 164.6705 | 215.0570 | 217.6989 | 4.7320 | 37.4866 |
| Tb927.11.1070 | 20200.7522 | 24350.7253 | 35162.6586 | 893.7996 | 743.9080 | 951.9531 | 4.9439 | 37.3192 |
| Tb927.6.600 | 6312.8519 | 11297.7578 | 12377.7995 | 167.3122 | 109.5574 | 87.1893 | 6.3651 | 37.0440 |
| Tb927.7.1220 | 5037.5661 | 3315.6735 | 3124.0595 | 99.5068 | 133.4526 | 131.3322 | 4.9772 | 36.7859 |
| Tb927.3.2070 | 9886.2702 | 18438.4401 | 13028.2407 | 369.8481 | 461.6738 | 428.5434 | 5.0363 | 35.9894 |
| Tb927.3.1590 | 14130.9899 | 18485.8782 | 26079.7808 | 555.6528 | 697.0193 | 622.3887 | 4.9683 | 35.6429 |
| Tb927.7.5790 | 9173.8304 | 9897.0855 | 6894.6770 | 1.3209 | 8.5662 | 0.8225 | 11.2768 | 35.4057 |
| Tb927.5.4500 | 7670.4143 | 7000.8647 | 11053.6176 | 21.5745 | 65.8246 | 67.7225 | 7.3718 | 35.0105 |
| Tb927.9.1680 | 11967.4918 | 9767.2549 | 8611.0652 | 173.9167 | 101.4420 | 63.6098 | 6.4858 | 34.9036 |
| Tb927.10.5470 | 6144.5591 | 10336.5121 | 6688.8658 | 287.5129 | 218.6639 | 202.6190 | 5.0310 | 34.8233 |
| Tb927.5.1910 | 5248.8671 | 6691.2687 | 4852.0974 | 155.4243 | 248.8710 | 235.5207 | 4.7135 | 34.7159 |
| Tb927.5.2580 | 11264.4017 | 24989.8913 | 30961.0024 | 280.0279 | 296.2106 | 283.5022 | 6.2887 | 34.4358 |
| Tb927.7.6470 | 15389.4465 | 11732.1910 | 10195.4235 | 727.3679 | 655.9916 | 791.0094 | 4.1010 | 34.3913 |
| Tb927.10.15670 | 1935.3678 | 2604.1020 | 3357.0534 | 42.2684 | 61.7669 | 74.0286 | 5.4683 | 34.2968 |
| Tb927.4.3700 | 8360.4150 | 6983.3875 | 12348.6752 | 354.4378 | 365.6421 | 399.2061 | 4.6288 | 33.5704 |
| Tb927.10.10020 | 47553.9506 | 51929.7382 | 27054.4718 | 1510.2131 | 1316.4917 | 1333.0633 | 4.9269 | 32.8443 |
| Tb927.9.11130 | 12990.3384 | 29960.9048 | 31415.3405 | 443.3774 | 426.5073 | 400.5770 | 5.8713 | 32.7656 |
| Tb927.9.10680 | 5383.5014 | 4256.9452 | 3325.9875 | 241.7222 | 241.2065 | 206.4576 | 4.2338 | 32.5493 |
| Tb927.9.3760 | 3975.4512 | 3375.5953 | 4131.7580 | 191.0882 | 273.2171 | 269.5190 | 3.9676 | 32.4267 |
| Tb927.7.2670 | 4151.2237 | 3120.9276 | 2760.9774 | 93.7829 | 42.8311 | 58.1262 | 5.6878 | 32.3240 |
| Tb927.5.530 | 4183.0124 | 2731.4358 | 3879.3480 | 238.1998 | 213.7045 | 224.5534 | 3.9963 | 32.0049 |
| Tb927.10.540 | 2567.4010 | 1480.5680 | 1656.1981 | 33.4624 | 55.4550 | 50.9975 | 5.3487 | 32.0049 |
| Tb927.10.11840 | 3629.5159 | 4706.3588 | 3642.4709 | 342.5498 | 368.7980 | 311.7427 | 3.5496 | 31.9975 |
| Tb927.1.1660 | 12749.1186 | 9984.4715 | 14076.7131 | 315.2515 | 146.9782 | 306.5333 | 5.5810 | 31.7361 |
| Tb927.11.3100 | 1664.2293 | 1053.6252 | 1518.3434 | 75.2905 | 63.5703 | 57.3036 | 4.4347 | 31.6057 |
| Tb927.4.4750 | 10492.1244 | 9607.4635 | 7420.8548 | 199.8941 | 132.1000 | 74.5770 | 6.0823 | 31.6018 |
| Tb927.5.3860 | 4607.4843 | 3575.3346 | 6745.1726 | 29.4998 | 78.8993 | 46.0622 | 6.5957 | 31.5007 |
| Tb927.11.15080 | 15484.8124 | 18121.3539 | 22470.3174 | 207.3791 | 217.7622 | 69.6417 | 6.8257 | 31.2852 |
| Tb927.10.1350 | 14267.4941 | 13976.7621 | 7024.7653 | 325.8186 | 284.4885 | 350.6763 | 5.1975 | 31.1540 |
| Tb927.11.1220 | 19486.4425 | 23559.2581 | 27444.7365 | 2175.4994 | 2242.5445 | 2161.0870 | 3.4215 | 30.8057 |
| Tb927.7.1520 | 14800.4215 | 11352.6862 | 24194.4720 | 496.6532 | 487.8233 | 402.2221 | 5.1824 | 30.5651 |
| Tb927.11.1080 | 3416.3449 | 12925.6337 | 14315.5318 | 52.8354 | 49.1430 | 31.5307 | 7.8448 | 30.4994 |
| Tb927.1.1330 | 1451.0584 | 2736.4293 | 1834.8267 | 72.2084 | 71.6857 | 55.6585 | 4.9167 | 30.3728 |
| Tb927.6.3920 | 3550.9792 | 3862.4600 | 2937.6644 | 37.4251 | 12.1730 | 42.7721 | 6.8035 | 30.2337 |
| Tb927.7.340 | 3223.7431 | 5278.1127 | 5123.9236 | 228.0730 | 210.0977 | 255.2616 | 4.2959 | 30.2087 |
| Tb927.10.13330 | 13132.4523 | 9322.8349 | 8741.1534 | 615.0926 | 610.9063 | 744.3988 | 3.9847 | 30.1593 |
| Tb927.10.9220 | 2167.2380 | 1420.6462 | 495.1120 | 1.3209 | 1.3526 | 0.5484 | 10.3657 | 30.0948 |
| Tb927.3.5450 | 14570.4213 | 10498.8004 | 11003.1356 | 769.6363 | 732.1858 | 521.2162 | 4.1566 | 30.0034 |
| Tb927.6.910 | 4136.2644 | 5789.9448 | 4844.3309 | 194.1703 | 130.7475 | 92.3987 | 5.1467 | 29.8208 |
| Tb927.8.7180 | 2859.1086 | 10701.0365 | 7884.9010 | 26.4177 | 49.5939 | 21.6602 | 7.7812 | 29.5993 |
| Tb927.10.5890 | 2789.9215 | 2868.7566 | 2739.6196 | 261.9757 | 208.2942 | 172.1851 | 3.7094 | 29.5960 |
| Tb927.10.2130 | 2810.4907 | 2324.4669 | 1933.8491 | 47.9922 | 97.3843 | 73.2061 | 5.0154 | 28.9790 |
| Tb927.11.10500 | 2026.9939 | 4019.7547 | 2687.1960 | 20.6939 | 34.2649 | 53.4651 | 6.3268 | 28.8710 |
| Tb927.11.16210 | 21496.6071 | 32330.3130 | 29269.8552 | 44.0295 | 2.7051 | 16.1766 | 10.3684 | 28.7348 |
| Tb927.9.3030 | 3825.8575 | 3585.3216 | 6714.1068 | 53.7160 | 115.4185 | 71.5610 | 5.8757 | 28.4675 |
| Tb927.11.1910 | 6361.4699 | 6154.4692 | 4436.5917 | 457.9072 | 443.1888 | 523.4097 | 3.5727 | 27.5759 |
| Tb927.10.6300 | 2541.2221 | 3820.0154 | 2782.3352 | 161.5884 | 222.2707 | 190.0068 | 3.9938 | 27.5411 |
| Tb927.5.1160 | 3507.9710 | 2311.9832 | 2832.8172 | 88.9397 | 48.2413 | 102.8175 | 5.1702 | 27.4954 |
| Tb927.10.3480 | 9345.8631 | 6940.9429 | 3252.2061 | 64.2831 | 26.1495 | 22.7569 | 7.4340 | 27.3227 |
| Tb927.7.710 | 9974.1564 | 23404.4601 | 22334.4043 | 483.4443 | 514.8745 | 492.4273 | 5.2239 | 27.1007 |
| Tb927.10.13710 | 8624.0738 | 12631.0181 | 18309.4351 | 343.8707 | 163.6598 | 196.5871 | 5.8125 | 26.9534 |
| Tb927.11.11370 | 2677.7263 | 3223.2940 | 3894.8809 | 277.3861 | 201.9823 | 213.0379 | 3.8228 | 26.7419 |
| Tb927.3.5160 | 14892.0476 | 16997.8200 | 21297.5816 | 1527.8249 | 1185.7443 | 1068.4796 | 3.8140 | 26.7182 |
| Tb927.8.3220 | 13381.1518 | 21142.4118 | 17024.0856 | 1180.8722 | 842.6449 | 794.0254 | 4.1935 | 26.5579 |
| Tb927.11.2410 | 12689.2811 | 15107.7862 | 17185.2397 | 1855.4047 | 1790.3386 | 1787.1055 | 3.0496 | 26.5264 |
| Tb927.10.8610 | 2004.5549 | 2416.8463 | 3238.6148 | 111.8350 | 76.6451 | 56.7553 | 4.9672 | 26.5074 |
| Tb927.10.13513 | 7010.3323 | 4946.0460 | 7403.3803 | 81.0143 | 185.3007 | 181.7814 | 5.4325 | 26.4915 |
| Tb927.3.1530 | 5594.8024 | 7028.3289 | 11707.9421 | 24.6565 | 2.2543 | 13.9832 | 9.2158 | 26.4755 |
| Tb927.8.1540 | 12197.4920 | 7392.8532 | 7609.1915 | 590.4361 | 549.5902 | 555.2146 | 4.0041 | 26.2113 |
| Tb927.7.7100 | 35702.3939 | 52209.3733 | 51140.2134 | 4425.4087 | 4408.8948 | 4547.5501 | 3.3773 | 25.6376 |
| Tb927.11.16790 | 24228.5611 | 25399.3570 | 12414.6902 | 836.5612 | 859.7773 | 874.0860 | 4.5931 | 25.6324 |
| Tb927.8.5600 | 8016.3496 | 10910.7628 | 6114.1475 | 532.3171 | 516.2271 | 549.7310 | 3.9696 | 25.6307 |

| | | | | | | | | |
|---|---|---|---|---|---|---|---|---|
| Tb927.10.8990 | 4702.8503 | 7352.9054 | 4906.4626 | 234.2371 | 125.3372 | 225.9243 | 4.8559 | 25.5962 |
| Tb927.1.1090 | 1447.3185 | 594.2246 | 1196.0352 | 28.6192 | 25.6986 | 27.9664 | 5.2985 | 25.5329 |
| Tb927.6.1660 | 11137.2471 | 20425.8468 | 18150.2227 | 266.8190 | 71.2348 | 139.2835 | 6.7026 | 25.0914 |
| Tb927.4.330 | 2380.4089 | 4276.9192 | 3749.2597 | 70.0070 | 22.5427 | 54.0135 | 6.1488 | 24.9063 |
| Tb927.10.16070 | 1378.1315 | 1727.7455 | 1644.5484 | 184.4838 | 164.1106 | 137.9126 | 3.2884 | 24.7919 |
| Tb927.8.4050 | 706.8300 | 1160.9851 | 1563.0006 | 2.2015 | 6.3119 | 10.9672 | 7.4375 | 24.7624 |
| Tb927.9.4530 | 5981.8760 | 6316.7574 | 9104.2356 | 87.1785 | 187.1041 | 222.9084 | 5.4270 | 24.4170 |
| Tb927.7.2510 | 7659.1947 | 9175.5271 | 5906.3947 | 684.2190 | 573.0346 | 714.7874 | 3.5273 | 23.6916 |
| Tb927.10.14880 | 140.2440 | 132.3273 | 203.8696 | 2.6418 | 2.2543 | 1.9193 | 6.1473 | 23.6738 |
| Tb927.6.1940 | 8048.1382 | 4384.2791 | 5760.7735 | 371.6093 | 332.2789 | 410.4475 | 4.0290 | 23.6495 |
| Tb927.3.780 | 4039.0285 | 11744.6747 | 8659.6056 | 118.8797 | 39.6751 | 72.9319 | 6.7224 | 23.6304 |
| Tb927.10.6960 | 4530.8176 | 7909.6789 | 4384.1680 | 258.4534 | 325.5161 | 256.6325 | 4.3231 | 23.6294 |
| Tb927.11.16920 | 7365.6172 | 7707.4427 | 8603.2987 | 1284.3416 | 1154.1845 | 1361.0297 | 2.6394 | 23.2607 |
| Tb927.10.4540 | 14974.3241 | 6289.2933 | 6133.5637 | 1.7612 | 20.7393 | 20.0151 | 9.3282 | 23.2362 |
| Tb927.4.720 | 5129.1922 | 7525.1806 | 2522.1587 | 109.6335 | 61.3161 | 58.1262 | 6.0507 | 23.1996 |
| Tb927.2.4400 | 24976.5294 | 18151.3148 | 18981.2341 | 2166.6935 | 2604.1289 | 2226.0677 | 3.1501 | 22.9670 |
| Tb927.9.11830 | 1411.7900 | 2349.4343 | 2623.1227 | 137.3722 | 109.1065 | 113.7847 | 4.1475 | 22.8075 |
| Tb927.11.14010 | 2408.4577 | 3390.5757 | 3199.7825 | 133.8498 | 96.0318 | 53.7393 | 4.9898 | 22.7508 |
| Tb927.11.6930 | 4248.4596 | 6221.8812 | 11577.8538 | 192.4091 | 115.4185 | 108.0269 | 5.7290 | 22.7508 |
| Tb927.11.15560 | 2391.6284 | 4162.0690 | 1830.9435 | 114.9171 | 84.7604 | 97.3339 | 4.8189 | 22.6808 |
| Tb927.11.370 | 15507.2515 | 29970.8917 | 19816.1288 | 981.8587 | 1144.7166 | 1344.0305 | 4.2336 | 22.6449 |
| Tb927.5.3620 | 5478.8673 | 5175.7463 | 3704.6026 | 371.1690 | 248.8710 | 376.7234 | 3.8482 | 22.5855 |
| Tb927.2.5860 | 10095.7013 | 12126.6762 | 8016.9308 | 504.1382 | 764.1964 | 786.0742 | 3.8794 | 22.4469 |
| Tb927.1.345 | 9925.5385 | 8304.1641 | 7092.7218 | 159.8272 | 36.5191 | 63.6098 | 6.6067 | 22.4005 |
| Tb927.1.305 | 10191.0672 | 8119.4052 | 6958.7503 | 152.3422 | 34.2649 | 59.4971 | 6.6827 | 22.3346 |
| Tb927.10.13820 | 4166.1831 | 2516.7160 | 3807.5082 | 226.7521 | 284.9393 | 281.3087 | 3.7257 | 22.3216 |
| Tb927.3.5200 | 4347.5654 | 2998.5872 | 2891.0656 | 169.0734 | 252.9287 | 151.0732 | 4.1599 | 22.3183 |
| Tb927.8.4200 | 4723.4194 | 2893.7241 | 4801.6154 | 292.3561 | 259.2407 | 194.3936 | 4.0580 | 22.0808 |
| Tb927.6.660 | 16337.4962 | 11582.3864 | 11964.2353 | 27.2983 | 0.9017 | 17.5475 | 9.7663 | 21.9926 |
| Tb927.6.880 | 112584.1791 | 151462.3605 | 139990.4850 | 20431.0259 | 18574.7065 | 18939.2601 | 2.8017 | 21.8828 |
| Tb927.9.3440 | 2832.9297 | 3947.3492 | 4127.8748 | 322.7365 | 201.0806 | 260.4710 | 3.7978 | 21.8450 |
| Tb927.7.1280 | 9860.0913 | 3487.9487 | 6387.9153 | 136.0513 | 73.0382 | 150.5248 | 5.7775 | 21.8115 |
| Tb927.5.1220 | 61812.0951 | 98324.1992 | 58423.2135 | 6091.4864 | 5429.6267 | 5677.4460 | 3.6677 | 21.6460 |
| Tb927.11.10180 | 1753.9855 | 3190.8364 | 2720.2035 | 184.4838 | 131.6492 | 143.9445 | 4.0583 | 21.6135 |
| Tb927.10.5860 | 989.1880 | 951.2587 | 996.0488 | 138.6930 | 107.7539 | 143.1220 | 2.9131 | 21.2778 |
| Tb927.2.2940 | 1851.2214 | 2574.1411 | 5028.7844 | 66.0443 | 98.2860 | 80.8831 | 5.2690 | 21.1843 |
| Tb927.2.4930 | 953.6595 | 1827.6152 | 1032.9395 | 21.1342 | 36.0683 | 12.6123 | 5.7782 | 21.1843 |
| Tb927.2.5180 | 8913.9115 | 2426.8333 | 7259.7007 | 65.1637 | 72.5874 | 26.3213 | 6.8273 | 21.1564 |
| Tb927.1.1100 | 1015.3669 | 664.1334 | 1023.2314 | 68.6861 | 45.5362 | 64.1581 | 3.9210 | 20.9232 |
| Tb927.3.1450 | 5362.9323 | 6761.1775 | 11632.2191 | 26.8580 | 1.3526 | 11.5156 | 9.2247 | 20.8718 |
| Tb927.5.580 | 1346.3428 | 1360.7244 | 2518.2754 | 56.3578 | 83.8587 | 85.8184 | 4.5302 | 20.7594 |
| Tb927.10.7320 | 10765.1329 | 3994.7873 | 8702.3211 | 77.9323 | 22.5427 | 14.5315 | 7.6753 | 20.4198 |
| Tb927.7.1260 | 9643.1805 | 3565.3477 | 6395.6818 | 147.4989 | 68.0789 | 156.0084 | 5.7207 | 20.4154 |
| Tb927.10.8120 | 3446.2637 | 3125.9211 | 4007.4946 | 488.7279 | 476.5520 | 363.5627 | 2.9937 | 20.0234 |
| Tb927.11.4790 | 1361.3022 | 2084.7796 | 2739.6196 | 144.8572 | 113.6150 | 111.8655 | 4.0624 | 19.8093 |
| Tb927.11.14330 | 854.5537 | 966.2392 | 988.2823 | 151.0213 | 137.0594 | 164.2338 | 2.6335 | 19.7503 |
| Tb927.10.7670 | 12270.4189 | 18780.4938 | 9331.4046 | 734.4127 | 774.5660 | 962.6461 | 4.0300 | 19.7082 |
| Tb927.4.2380 | 12835.1350 | 9375.2664 | 14894.1333 | 908.3293 | 1276.3658 | 868.8765 | 3.6032 | 19.5057 |
| Tb927.3.4240 | 4009.1098 | 2277.0288 | 7088.8386 | 0.4403 | 8.5662 | 0.5484 | 10.4767 | 18.9616 |
| Tb927.10.8040 | 2363.5796 | 2232.0874 | 2017.3386 | 315.6918 | 393.1441 | 299.6788 | 2.7135 | 18.9303 |
| Tb927.7.740 | 2990.0030 | 4147.0886 | 5976.2928 | 234.2371 | 126.2389 | 114.3331 | 4.7883 | 18.8201 |
| Tb927.9.11490 | 385.2036 | 494.3549 | 460.1629 | 55.9175 | 64.9229 | 58.1262 | 2.9037 | 18.5601 |
| Tb927.10.11890 | 536.6672 | 701.5845 | 902.8513 | 68.2458 | 58.6109 | 51.2717 | 3.5890 | 18.5385 |
| Tb927.9.5710 | 5501.3064 | 2631.5661 | 7661.6152 | 141.3348 | 184.3990 | 202.3449 | 4.9023 | 18.4916 |
| Tb927.8.6330 | 1710.9773 | 1500.5420 | 1514.4602 | 127.2454 | 209.1959 | 143.6703 | 3.2999 | 18.2914 |
| Tb927.9.11470 | 422.6021 | 426.9429 | 448.5132 | 51.5146 | 68.0789 | 60.8680 | 2.8466 | 18.2622 |
| Tb927.10.6850 | 5693.9082 | 7240.5520 | 12597.2020 | 381.2958 | 438.6803 | 533.8285 | 4.2370 | 18.1112 |
| Tb927.11.7180 | 6808.3809 | 4863.6535 | 6752.9391 | 956.3215 | 863.3841 | 875.1827 | 2.7735 | 18.0087 |
| Tb927.1.1175 | 2314.9617 | 2681.5010 | 1986.2728 | 54.5966 | 131.1983 | 127.2195 | 4.4785 | 17.9769 |
| Tb927.9.10520 | 12859.4439 | 21262.2554 | 6611.2011 | 97.3053 | 159.6021 | 308.4525 | 6.1700 | 17.9262 |
| Tb927.9.3340 | 3320.9790 | 3445.5040 | 3749.2597 | 682.4578 | 630.2930 | 763.3172 | 2.3404 | 17.9111 |
| Tb927.7.6250 | 3221.8732 | 4836.1894 | 2832.8172 | 286.6323 | 245.2642 | 359.9984 | 3.6094 | 17.6085 |
| Tb927.11.11360 | 2969.4339 | 3205.8168 | 3964.7791 | 363.6840 | 194.3178 | 237.4399 | 3.6724 | 17.5113 |
| Tb927.8.590 | 807.8057 | 853.8858 | 691.2152 | 28.6192 | 12.1730 | 7.1287 | 5.6271 | 17.5060 |
| Tb927.9.12690 | 3033.0112 | 2174.6623 | 2813.4010 | 240.4013 | 263.2983 | 360.2726 | 3.2142 | 17.4634 |
| Tb927.11.4540 | 2486.9944 | 1008.6838 | 2234.7996 | 79.2532 | 55.9058 | 91.3020 | 4.6605 | 17.4476 |
| Tb927.3.3180 | 2412.1976 | 1765.1966 | 1172.7358 | 127.6857 | 100.9911 | 134.6224 | 3.8798 | 17.4142 |
| Tb927.6.4620 | 731.1390 | 471.8842 | 933.9171 | 27.7386 | 32.4614 | 47.9815 | 4.3003 | 17.4070 |
| Tb927.7.2150 | 5020.7368 | 2981.1100 | 4378.3432 | 480.3622 | 403.0629 | 468.5737 | 3.1950 | 17.1104 |
| Tb927.5.3570 | 3186.3447 | 4304.3833 | 2786.2184 | 479.4817 | 432.3683 | 408.5283 | 2.9603 | 17.0382 |
| Tb927.7.2260 | 7868.6259 | 6279.3063 | 3677.4200 | 416.9597 | 409.8257 | 471.8638 | 3.7787 | 17.0118 |
| Tb927.9.15350 | 553.4965 | 439.4266 | 269.8846 | 1.3209 | 7.2137 | 1.6451 | 6.9841 | 16.9529 |
| Tb927.1.1840 | 1808.2132 | 1652.8432 | 1887.2504 | 343.8707 | 267.3560 | 335.5964 | 2.4978 | 16.7931 |
| Tb927.8.4100 | 742.3585 | 1066.1089 | 1429.0291 | 0.8806 | 8.5662 | 10.9672 | 7.2955 | 16.7821 |
| Tb927.9.12310 | 587.1551 | 1158.4883 | 1601.8329 | 35.6639 | 24.7969 | 48.2557 | 4.9410 | 16.5764 |

| | | | | | | | | |
|---|---|---|---|---|---|---|---|---|
| Tb927.9.10690 | 231.8702 | 239.6872 | 186.3951 | 13.2089 | 18.9358 | 20.8377 | 3.6272 | 16.5122 |
| Tb927.3.2980 | 3500.4914 | 3385.5822 | 3491.0249 | 828.6359 | 893.5913 | 775.6553 | 2.0548 | 16.3600 |
| Tb927.5.4090 | 9123.3426 | 8636.2308 | 8257.6912 | 1952.2697 | 1527.0402 | 1556.5201 | 2.3692 | 16.3333 |
| Tb927.7.7230 | 2417.8073 | 1542.9866 | 1582.4167 | 200.3344 | 186.2024 | 135.9933 | 3.4083 | 16.2501 |
| Tb927.8.4930 | 699.3503 | 961.2457 | 788.2959 | 69.5667 | 36.9700 | 70.7384 | 3.7854 | 16.2324 |
| Tb927.9.13430 | 964.8790 | 1113.5470 | 1304.7657 | 115.3574 | 149.2325 | 168.3465 | 2.9651 | 16.0384 |
| Tb927.7.3040 | 923.7408 | 634.1725 | 1097.0128 | 74.4099 | 97.3843 | 69.0934 | 3.4643 | 16.0083 |
| Tb927.3.2600 | 3119.0275 | 2429.3300 | 3516.2659 | 169.5137 | 257.8881 | 324.0808 | 3.5918 | 15.9739 |
| Tb927.11.16020 | 5336.7534 | 4718.8425 | 6411.2147 | 878.3893 | 630.2930 | 828.8462 | 2.8165 | 15.9696 |
| Tb927.11.12160 | 321.6263 | 339.5569 | 436.8635 | 20.2536 | 20.2884 | 35.3692 | 3.8459 | 15.9660 |
| Tb927.2.5030 | 8777.4073 | 16768.1197 | 4822.9732 | 299.4008 | 233.0912 | 386.0455 | 5.0467 | 15.6005 |
| Tb927.7.3080 | 4874.8830 | 2778.8739 | 1341.6564 | 79.6935 | 109.5574 | 66.6257 | 5.1366 | 15.5592 |
| Tb927.5.520 | 10836.1898 | 6206.9008 | 14853.3594 | 760.3901 | 724.0705 | 577.6973 | 3.9514 | 15.5145 |
| Tb927.11.3180 | 4315.7767 | 3036.0383 | 4279.3208 | 552.5707 | 564.0175 | 664.3382 | 2.7073 | 15.3435 |
| Tb927.11.14420 | 4055.8578 | 3705.1652 | 3580.3392 | 839.2030 | 868.7944 | 700.2558 | 2.2358 | 15.2541 |
| Tb927.7.1290 | 345.9353 | 454.4071 | 378.6150 | 20.2536 | 37.4208 | 36.4659 | 3.6428 | 15.2287 |
| Tb927.6.3060 | 1518.3755 | 2569.1476 | 3081.3440 | 129.8871 | 47.3396 | 58.9487 | 4.9247 | 15.1736 |
| Tb927.9.6440 | 9755.3757 | 6811.1123 | 3376.4695 | 258.4534 | 325.9670 | 168.0724 | 4.7286 | 15.1464 |
| Tb927.9.11330 | 1267.8062 | 1582.9345 | 1827.0603 | 50.6340 | 50.9464 | 119.8167 | 4.3976 | 15.0588 |
| Tb927.10.9770 | 553.4965 | 506.8386 | 786.3543 | 65.1637 | 53.6515 | 37.8368 | 3.5631 | 15.0569 |
| Tb927.4.4470 | 6095.9411 | 6526.4838 | 6877.2025 | 1541.9144 | 1509.9078 | 1728.7051 | 2.0281 | 14.9666 |
| Tb927.11.5190 | 6914.9664 | 4254.4485 | 3335.6956 | 437.6536 | 304.7769 | 380.0135 | 3.6919 | 14.8526 |
| Tb927.1.3830 | 2453.3358 | 4666.4109 | 4219.1307 | 405.5120 | 345.8045 | 406.3348 | 3.2917 | 14.5382 |
| Tb927.3.3040 | 3440.6539 | 4284.4094 | 3623.0547 | 881.0310 | 890.8862 | 837.0716 | 2.1208 | 14.4402 |
| Tb927.9.10790 | 1884.8800 | 803.9509 | 850.4276 | 35.6639 | 65.8246 | 34.8209 | 4.7008 | 14.4246 |
| Tb927.11.1590 | 1516.5056 | 1939.9686 | 1770.7534 | 125.0439 | 167.7174 | 238.2625 | 3.2977 | 14.3838 |
| Tb927.4.320 | 3665.0444 | 2446.8072 | 2471.6767 | 285.7517 | 393.5950 | 388.2389 | 3.0072 | 14.3247 |
| Tb927.4.830 | 1501.5462 | 898.8271 | 1817.3522 | 143.9766 | 107.3031 | 124.4777 | 3.4891 | 14.2325 |
| Tb927.8.7960 | 11836.5974 | 6748.6938 | 5187.9969 | 657.8013 | 404.4154 | 482.2827 | 3.9442 | 13.8745 |
| Tb927.5.1880 | 497.3989 | 476.8777 | 541.7108 | 101.2679 | 115.8693 | 103.9142 | 2.2404 | 13.8237 |
| Tb927.9.17670 | 99.1058 | 234.6938 | 89.3143 | 0.4403 | 1.8034 | 0.5484 | 7.2964 | 13.7622 |
| Tb927.10.7590 | 1940.9776 | 1315.7831 | 910.6177 | 98.6262 | 40.5768 | 52.9167 | 4.4400 | 13.5736 |
| Tb927.10.14150 | 794.7163 | 1745.2227 | 1176.6191 | 52.8354 | 50.4956 | 97.8823 | 4.2039 | 13.5111 |
| Tb927.10.7400 | 4878.6228 | 7045.8061 | 3708.4858 | 660.0028 | 607.7503 | 600.1801 | 3.0649 | 13.4518 |
| Tb927.7.1000 | 1926.0182 | 4721.3392 | 3205.6074 | 227.1924 | 282.2342 | 242.3752 | 3.7120 | 13.4336 |
| Tb927.4.760 | 8842.8545 | 19224.9139 | 13942.7416 | 1210.8123 | 1423.3440 | 1413.3981 | 3.3755 | 13.3550 |
| Tb927.4.4170 | 4184.8823 | 2738.9260 | 3306.5714 | 577.6675 | 593.7738 | 629.2432 | 2.5064 | 13.3089 |
| Tb927.1.3200 | 1608.1317 | 1595.4182 | 1034.8811 | 120.6409 | 196.5721 | 138.1867 | 3.2186 | 13.2351 |
| Tb927.10.12910 | 1290.2452 | 606.7083 | 1250.4004 | 94.6635 | 77.9976 | 93.2212 | 3.5657 | 13.1654 |
| Tb927.6.170 | 478.6997 | 421.9494 | 365.0237 | 20.6939 | 46.8887 | 32.9016 | 3.6556 | 13.1332 |
| Tb927.11.16390 | 2195.2868 | 3672.7076 | 1945.4988 | 315.2515 | 259.6915 | 244.8428 | 3.2525 | 13.0927 |
| Tb927.9.9730 | 7640.4955 | 6960.9169 | 6956.8087 | 0.8806 | 39.2242 | 36.1918 | 8.1408 | 12.9034 |
| Tb927.7.3670 | 2660.8970 | 6274.3128 | 4568.6215 | 398.9076 | 402.6120 | 413.4635 | 3.4741 | 12.9030 |
| Tb927.10.1490 | 3188.2146 | 3787.5577 | 5079.2664 | 647.6745 | 674.9274 | 698.0624 | 2.5767 | 12.8976 |
| Tb927.4.4650 | 1555.7739 | 3502.9291 | 3316.2795 | 217.0656 | 265.5526 | 239.6334 | 3.5353 | 12.5812 |
| Tb927.11.5000 | 3049.8405 | 4114.6309 | 5562.7287 | 573.2646 | 386.3813 | 369.0463 | 3.2601 | 12.5563 |
| Tb927.4.1990 | 1675.4489 | 1116.0437 | 1741.6292 | 257.5728 | 207.3925 | 236.3432 | 2.6929 | 12.5406 |
| Tb927.7.7090 | 4564.4762 | 6109.5278 | 5514.1883 | 123.2827 | 11.2713 | 32.6274 | 6.5983 | 12.5131 |
| Tb927.1.4100 | 2565.5311 | 2728.9391 | 2778.4519 | 713.2785 | 603.6926 | 531.3609 | 2.1271 | 12.3652 |
| Tb927.4.2460 | 525.4477 | 599.2181 | 432.9803 | 47.5519 | 81.6045 | 63.6098 | 3.0140 | 12.3359 |
| Tb927.2.2970 | 2292.5226 | 2169.6689 | 3345.4037 | 175.2376 | 63.1195 | 50.1749 | 4.7595 | 12.2425 |
| Tb927.6.400 | 5813.5831 | 1101.0632 | 3139.5924 | 85.4173 | 118.5744 | 68.5450 | 5.2061 | 12.1911 |
| Tb927.9.14300 | 1499.6763 | 2052.3220 | 2190.1424 | 2.2015 | 27.9529 | 29.8856 | 6.5761 | 12.0904 |
| Tb927.11.7890 | 6800.9012 | 5195.7202 | 2854.1749 | 471.9966 | 446.7957 | 496.8142 | 3.3910 | 11.9679 |
| Tb927.8.3330 | 433.8216 | 554.2767 | 555.3021 | 68.6861 | 31.5597 | 44.4172 | 3.4156 | 11.9531 |
| Tb927.7.3420 | 2935.7753 | 1203.4297 | 2772.6271 | 145.7378 | 198.3755 | 191.3777 | 3.6903 | 11.8058 |
| Tb927.5.2130 | 4919.7611 | 8206.7912 | 6366.5576 | 962.9260 | 1178.5306 | 1044.3518 | 2.6131 | 11.7365 |
| Tb927.11.7360 | 10108.7907 | 10770.9453 | 5900.5698 | 1267.1701 | 1273.2098 | 1061.8993 | 2.8942 | 11.7320 |
| Tb927.10.12470 | 1103.2532 | 694.0943 | 1782.4031 | 33.0222 | 65.3737 | 79.5122 | 4.3292 | 11.6582 |
| Tb927.7.4750 | 24178.0733 | 17379.8215 | 21260.6909 | 2538.7431 | 3765.5270 | 3856.8906 | 2.6281 | 11.6290 |
| Tb927.11.7310 | 18682.3766 | 13876.8924 | 17006.6111 | 1788.9201 | 2747.0494 | 2955.1124 | 2.7261 | 11.5967 |
| Tb927.4.4720 | 3539.7597 | 4281.9126 | 6871.3776 | 654.2789 | 545.5325 | 635.2751 | 3.0012 | 11.5818 |
| Tb927.5.3340 | 45753.2171 | 34512.4655 | 45765.8214 | 4927.7857 | 7746.1111 | 7376.2655 | 2.6521 | 11.5405 |
| Tb927.5.2940 | 450.6509 | 424.4462 | 757.2301 | 42.2684 | 63.1195 | 34.2725 | 3.5504 | 11.5251 |
| Tb927.10.7205 | 1129.4320 | 1215.9134 | 588.3095 | 38.7460 | 84.3096 | 72.6577 | 3.9050 | 11.5100 |
| Tb927.10.12540 | 1983.9857 | 3123.4243 | 3151.2421 | 452.6236 | 458.0670 | 510.7974 | 2.5382 | 11.2679 |
| Tb927.9.15080 | 1486.5869 | 1937.4718 | 2122.1859 | 412.5568 | 411.6291 | 410.9959 | 2.1666 | 11.1981 |
| Tb927.7.530 | 104.7156 | 147.3078 | 190.2783 | 6.1641 | 10.3696 | 12.3381 | 3.9265 | 11.1596 |
| Tb927.7.7190 | 1585.6927 | 2297.0027 | 3322.1043 | 91.5814 | 29.3055 | 13.1606 | 5.7508 | 11.1427 |
| Tb927.7.2580 | 1123.8223 | 1190.9460 | 1510.5769 | 233.7968 | 228.5826 | 297.7595 | 2.3306 | 11.0148 |
| Tb927.7.1140 | 4330.7361 | 1702.7781 | 3444.4261 | 0.4403 | 8.5662 | 28.2405 | 7.9822 | 10.9545 |
| Tb927.11.3080 | 465.6102 | 594.2246 | 349.4908 | 71.7681 | 75.2925 | 59.2229 | 2.7725 | 10.9281 |
| Tb927.5.1990 | 819.0252 | 1036.1480 | 1085.3631 | 105.2306 | 154.6427 | 179.3137 | 2.7418 | 10.9268 |
| Tb927.11.4400 | 602.1144 | 549.2833 | 759.1717 | 1.3209 | 18.4850 | 9.8705 | 6.0095 | 10.8163 |
| Tb927.7.7320 | 839.5943 | 3834.9958 | 3256.0894 | 46.2310 | 87.9164 | 107.2044 | 5.0372 | 10.8058 |

| | | | | | | | | |
|---|---|---|---|---|---|---|---|---|
| Tb927.5.3520 | 1989.5955 | 3300.6930 | 1611.5410 | 229.8342 | 224.9758 | 121.1876 | 3.5834 | 10.8044 |
| Tb927.7.6190 | 2406.5878 | 4296.8931 | 813.5369 | 29.4998 | 36.9700 | 3.8385 | 6.7448 | 10.7916 |
| Tb927.3.3120 | 3210.6537 | 1832.6087 | 1394.0800 | 211.3418 | 100.5403 | 141.4769 | 3.8280 | 10.7907 |
| Tb927.1.5150 | 951.7896 | 734.0422 | 856.2525 | 198.5732 | 175.8328 | 142.2994 | 2.3003 | 10.6212 |
| Tb927.3.5630 | 3450.0035 | 1815.1315 | 2793.9849 | 303.8038 | 378.7168 | 216.6022 | 3.1648 | 10.6006 |
| Tb927.1.4910 | 102.8456 | 72.4055 | 66.0149 | 3.5224 | 1.3526 | 4.1127 | 4.7186 | 10.5999 |
| Tb927.5.1540 | 5809.8433 | 4913.5884 | 8686.7882 | 1078.2834 | 1038.7661 | 1146.3467 | 2.5724 | 10.3371 |
| Tb927.7.2800 | 637.6429 | 1146.0046 | 498.9952 | 14.5297 | 52.2990 | 30.7082 | 4.5487 | 10.3259 |
| Tb927.4.1470 | 13194.1597 | 13557.3094 | 13604.9005 | 4759.5929 | 4160.4746 | 4139.5702 | 1.6277 | 10.2922 |
| Tb927.9.12730 | 574.0656 | 242.1840 | 611.6089 | 42.2684 | 42.3802 | 38.3852 | 3.5390 | 10.2849 |
| Tb927.5.1550 | 635.7730 | 222.2100 | 353.3740 | 20.6939 | 27.0512 | 32.3532 | 3.9175 | 10.2498 |
| Tb927.10.12970 | 1813.8230 | 1782.6738 | 2343.5300 | 435.8924 | 273.6680 | 349.3054 | 2.4881 | 10.2341 |
| Tb927.5.1260 | 989.1880 | 778.9835 | 1978.5063 | 83.6561 | 74.8417 | 124.4777 | 3.7259 | 10.1319 |
| Tb927.9.8200 | 906.9115 | 714.0682 | 1137.7867 | 92.4620 | 151.4867 | 144.2187 | 2.8293 | 10.1016 |
| Tb927.10.14400 | 287.9678 | 134.8241 | 186.3951 | 1.3209 | 9.0171 | 3.0160 | 5.5270 | 10.0732 |
| Tb927.3.1570 | 1858.7011 | 1902.5175 | 1881.4255 | 552.5707 | 543.2783 | 425.2532 | 1.8917 | 9.9482 |
| Tb927.10.11330 | 1473.4974 | 1165.9785 | 599.9592 | 121.5215 | 90.1707 | 114.6073 | 3.3111 | 9.8860 |
| Tb927.8.3930 | 1682.9285 | 1405.6658 | 2611.4730 | 319.6544 | 258.7898 | 293.3726 | 2.7091 | 9.8498 |
| Tb927.10.1420 | 2453.3358 | 2609.0955 | 5840.3797 | 355.7587 | 360.2318 | 348.7570 | 3.3562 | 9.7852 |
| Tb927.11.9590 | 875.1228 | 986.2131 | 2627.0059 | 40.9475 | 100.0894 | 65.8032 | 4.4400 | 9.7830 |
| Tb927.6.2470 | 3728.6217 | 10326.5252 | 8960.5560 | 798.6958 | 588.8145 | 626.5014 | 3.5144 | 9.7429 |
| Tb927.3.1150 | 2395.3683 | 3635.2564 | 5034.6093 | 473.3175 | 500.8981 | 571.6654 | 2.8394 | 9.6965 |
| Tb927.11.7216 | 314.1467 | 476.8777 | 895.0848 | 29.0595 | 51.8481 | 34.5467 | 3.8696 | 9.5484 |
| Tb927.9.10500 | 2660.8970 | 6054.5995 | 5281.1944 | 517.7874 | 548.2377 | 642.1296 | 3.0343 | 9.4877 |
| Tb927.11.780 | 1976.5061 | 2324.4669 | 5659.8095 | 240.8416 | 283.1359 | 261.0194 | 3.6656 | 9.4638 |
| Tb927.11.11660 | 7683.5037 | 16902.9438 | 6271.4184 | 1050.5447 | 841.7432 | 831.8622 | 3.5017 | 9.4420 |
| Tb927.6.3030 | 2716.9946 | 5415.4335 | 6052.0158 | 604.5255 | 651.4831 | 522.8613 | 2.9953 | 9.4194 |
| Tb927.10.13770 | 1632.4407 | 1972.4262 | 3640.5293 | 313.9306 | 197.9246 | 183.9748 | 3.3807 | 9.3917 |
| Tb927.4.2770 | 106.5855 | 139.8176 | 81.5479 | 11.8880 | 11.7222 | 7.6770 | 3.3970 | 9.3351 |
| Tb927.7.5460 | 1299.5948 | 1006.1871 | 819.3618 | 130.7677 | 162.7581 | 210.0219 | 2.6328 | 9.3267 |
| Tb927.11.1020 | 1191.1394 | 1310.7896 | 2155.1933 | 118.4395 | 209.1959 | 211.6670 | 3.1099 | 9.2605 |
| Tb927.6.1010 | 76.6667 | 109.8567 | 91.2559 | 9.6865 | 12.1730 | 11.7897 | 3.0391 | 9.2351 |
| Tb927.11.2020 | 11258.7919 | 19057.6322 | 4523.9644 | 26.4177 | 8.1154 | 182.6039 | 7.3240 | 9.2180 |
| Tb927.11.7250 | 396.4232 | 436.9299 | 471.8126 | 24.6565 | 63.1195 | 49.6266 | 3.2471 | 9.1937 |
| Tb927.6.1060 | 91.6261 | 109.8567 | 69.8982 | 10.5671 | 11.2713 | 9.8705 | 3.0966 | 9.0853 |
| Tb927.8.5530 | 3173.2552 | 1632.8693 | 2706.6122 | 320.0947 | 402.1612 | 428.2692 | 2.7072 | 9.0722 |
| Tb927.6.970 | 89.7562 | 132.3273 | 79.6062 | 10.5671 | 12.6239 | 10.1447 | 3.1766 | 9.0529 |
| Tb927.10.14890 | 925.6107 | 766.4998 | 1477.5695 | 159.3869 | 181.6939 | 154.3634 | 2.6784 | 9.0124 |
| Tb927.10.2030 | 2389.7585 | 1637.8628 | 2644.4805 | 420.0418 | 509.4643 | 397.0127 | 2.3311 | 8.9770 |
| Tb927.5.2600 | 13.0894 | 7.4902 | 23.2994 | 260.2146 | 228.1318 | 169.1691 | -3.8804 | 8.9536 |
| Tb927.10.10610 | 1372.5217 | 976.2261 | 1137.7867 | 180.9614 | 83.4079 | 72.9319 | 3.3711 | 8.9488 |
| Tb927.11.1150 | 1714.7172 | 3085.9732 | 5438.4653 | 322.7365 | 192.5144 | 286.7923 | 3.6742 | 8.8028 |
| Tb927.8.990 | 7.4797 | 12.4837 | 34.9491 | 295.4382 | 394.9475 | 419.2213 | -4.3283 | 8.7418 |
| Tb927.11.16340 | 886.3424 | 1235.8873 | 1698.9137 | 235.9983 | 205.5891 | 176.8461 | 2.6278 | 8.7404 |
| Tb927.6.850 | 534.7973 | 504.3419 | 568.8934 | 102.1485 | 146.0765 | 97.0597 | 2.2212 | 8.6746 |
| Tb927.10.7560 | 177.6425 | 1063.6121 | 2852.2333 | 0.4403 | 12.1730 | 6.8545 | 7.7161 | 8.6655 |
| Tb927.7.4700 | 1009.7571 | 1248.3710 | 1042.6476 | 319.6544 | 232.6403 | 236.0690 | 2.0658 | 8.6376 |
| Tb927.11.20300 | 153.3335 | 152.3013 | 304.8336 | 3.0821 | 8.1154 | 13.9832 | 4.5840 | 8.5790 |
| Tb927.9.5000 | 1909.1889 | 1335.7570 | 1863.9510 | 291.4755 | 317.4007 | 427.9950 | 2.3006 | 8.5551 |
| Tb927.5.3050 | 151.4636 | 222.2100 | 256.2933 | 20.6939 | 19.3867 | 33.7241 | 3.0855 | 8.5495 |
| Tb927.4.4070 | 357.1548 | 379.5048 | 398.0312 | 92.9023 | 66.2754 | 95.1405 | 2.1559 | 8.5475 |
| Tb927.11.13280 | 781.6268 | 771.4933 | 887.3183 | 73.9696 | 84.7604 | 160.6695 | 2.9313 | 8.5375 |
| Tb927.11.11250 | 1666.0992 | 3782.5642 | 2131.8939 | 284.8711 | 357.9775 | 200.4256 | 3.1684 | 8.3463 |
| Tb927.7.3290 | 4171.7928 | 2344.4408 | 1203.8017 | 165.1108 | 222.7215 | 245.1170 | 3.6083 | 8.2055 |
| Tb927.11.10230 | 895.6920 | 2641.5531 | 2968.7303 | 54.1563 | 134.8051 | 158.2019 | 4.2272 | 8.1718 |
| Tb927.4.3120 | 951.7896 | 1195.9394 | 1652.3149 | 281.7890 | 217.7622 | 245.3911 | 2.3509 | 8.1287 |
| Tb927.4.4780 | 37.3984 | 49.9348 | 75.7230 | 3.0821 | 1.3526 | 2.7418 | 4.4932 | 8.0776 |
| Tb927.4.4330 | 944.3099 | 1225.9004 | 852.3692 | 208.7000 | 260.1424 | 261.5678 | 2.0480 | 8.0610 |
| Tb927.10.4980 | 2722.6044 | 3802.5382 | 3512.3826 | 933.4262 | 685.2971 | 639.1137 | 2.1524 | 8.0546 |
| Tb927.11.15800 | 3453.7433 | 3185.8429 | 3265.7974 | 1244.7150 | 1153.7337 | 1035.5780 | 1.5285 | 8.0371 |
| Tb927.11.16870 | 772.2772 | 2194.6363 | 955.2749 | 51.5146 | 124.4355 | 96.2372 | 3.8483 | 7.9836 |
| Tb927.8.580 | 2616.0189 | 1380.6984 | 926.1506 | 188.8867 | 186.2024 | 132.4290 | 3.2787 | 7.9248 |
| Tb927.4.570 | 841.4643 | 711.5715 | 592.1928 | 46.6713 | 120.3778 | 94.0438 | 3.0383 | 7.7007 |
| Tb927.7.3550 | 4227.8905 | 1715.2618 | 2638.6556 | 375.1317 | 417.0393 | 430.7368 | 2.8112 | 7.6573 |
| Tb927.9.17760 | 979.8384 | 1063.6121 | 974.6910 | 334.6245 | 243.9117 | 304.8882 | 1.7720 | 7.5718 |
| Tb927.11.7210 | 4831.8748 | 6556.4447 | 5448.1734 | 1880.9418 | 1690.7000 | 1732.2695 | 1.6663 | 7.3468 |
| Tb927.11.1810 | 976.0985 | 1870.0598 | 2770.6855 | 213.5433 | 252.4779 | 244.0202 | 2.9837 | 7.2849 |
| Tb927.10.2790 | 5.6098 | 4.9935 | 5.8248 | 129.8871 | 128.9441 | 76.4962 | -4.3431 | 7.2682 |
| Tb927.4.1170 | 1860.5710 | 1116.0437 | 1432.9123 | 253.1698 | 363.3878 | 318.3230 | 2.2382 | 7.2572 |
| Tb927.9.9160 | 424.4720 | 117.3469 | 689.2735 | 17.6118 | 7.6645 | 2.4676 | 5.4823 | 7.2572 |
| Tb927.10.16400 | 151.4636 | 122.3404 | 50.4820 | 7.9253 | 4.0577 | 2.1934 | 4.5353 | 7.1549 |
| Tb927.10.3270 | 1136.9117 | 501.8452 | 1077.5967 | 83.6561 | 16.2307 | 46.8848 | 4.2104 | 7.1085 |
| Tb927.10.4050 | 1868.0507 | 636.6692 | 2696.9041 | 0.4403 | 27.9529 | 22.7569 | 6.6667 | 7.0295 |
| Tb927.6.710 | 2019.5142 | 2057.3155 | 4661.8191 | 402.4300 | 403.5137 | 258.5518 | 3.0377 | 7.0050 |
| Tb927.4.420 | 61.7074 | 14.9805 | 124.2634 | 0.4403 | 0.4509 | 1.0967 | 6.5969 | 6.9396 |

| | | | | | | | | |
|---|---|---|---|---|---|---|---|---|
| Tb927.9.4990 | 510.4883 | 219.7133 | 365.0237 | 30.8207 | 59.5126 | 40.5786 | 3.0670 | 6.9163 |
| Tb927.9.13795 | 738.6186 | 389.4918 | 359.1989 | 68.6861 | 49.1430 | 25.4987 | 3.3791 | 6.9060 |
| Tb927.11.6420 | 4770.1674 | 4469.1683 | 2260.0406 | 689.0622 | 713.2500 | 696.1431 | 2.4541 | 6.8761 |
| Tb927.10.2330 | 925.6107 | 1083.5861 | 1194.0936 | 367.6466 | 349.4113 | 304.3398 | 1.6493 | 6.7880 |
| Tb927.6.1040 | 63.5773 | 89.8827 | 81.5479 | 11.4477 | 11.2713 | 13.9832 | 2.6689 | 6.7753 |
| Tb927.10.11760 | 366.5044 | 506.8386 | 196.1032 | 40.9475 | 23.8952 | 48.8040 | 3.2301 | 6.7369 |
| Tb927.11.8090 | 1215.4484 | 1108.5535 | 322.3082 | 94.2232 | 53.2007 | 66.0774 | 3.6317 | 6.7339 |
| Tb927.11.10280 | 11357.8977 | 16391.1116 | 15530.9832 | 4636.3102 | 4137.9319 | 4315.3196 | 1.7252 | 6.7305 |
| Tb927.11.4390 | 6430.6569 | 4451.6911 | 883.4351 | 233.7968 | 181.2430 | 221.2633 | 4.2087 | 6.6549 |
| Tb927.11.14705 | 1552.0341 | 2099.7601 | 1555.2341 | 577.2272 | 492.3318 | 479.5409 | 1.7487 | 6.6349 |
| Tb927.11.605 | 4154.9636 | 951.2587 | 2566.8158 | 259.7743 | 198.3755 | 213.8604 | 3.5136 | 6.6346 |
| Tb927.10.11670 | 460.0005 | 649.1529 | 557.2437 | 142.6557 | 175.3819 | 153.5408 | 1.8202 | 6.6198 |
| Tb927.1.4870 | 67.3171 | 129.8306 | 42.7155 | 1.3209 | 1.3526 | 4.9352 | 4.9249 | 6.6032 |
| Tb927.9.2350 | 28.0488 | 24.9674 | 34.9491 | 0.4403 | 0.9017 | 1.0967 | 5.1320 | 6.5236 |
| Tb927.11.3890 | 5211.4687 | 2891.2273 | 3188.1328 | 861.2177 | 822.8073 | 875.1827 | 2.1415 | 6.5191 |
| Tb927.7.4150 | 1466.0177 | 4995.9809 | 4391.9345 | 467.5937 | 309.7362 | 259.3743 | 3.3882 | 6.5191 |
| Tb927.6.5240 | 56.0976 | 54.9283 | 54.3652 | 7.4850 | 8.1154 | 5.2094 | 3.0051 | 6.5138 |
| Tb927.11.20060 | 114.0652 | 177.2687 | 36.8907 | 6.6044 | 3.1560 | 1.6451 | 4.8645 | 6.3988 |
| Tb927.6.980 | 80.4066 | 137.3208 | 77.6646 | 11.8880 | 16.6816 | 11.7897 | 2.8700 | 6.3872 |
| Tb927.11.13960 | 1178.0500 | 644.1595 | 481.5207 | 19.3730 | 58.1601 | 82.2540 | 3.8477 | 6.3820 |
| Tb927.10.14000 | 966.7489 | 699.0878 | 1594.0664 | 115.3574 | 193.4161 | 179.8621 | 2.7382 | 6.3312 |
| Tb927.6.1990 | 2049.4330 | 541.7930 | 2660.0134 | 151.0213 | 94.2283 | 150.2507 | 3.7309 | 6.3013 |
| Tb927.5.3450 | 26.1789 | 49.9348 | 42.7155 | 192.8494 | 236.2471 | 217.9731 | -2.4570 | 6.2936 |
| Tb927.3.4560 | 4181.1424 | 16358.6540 | 6547.1278 | 837.4418 | 850.3094 | 942.9051 | 3.3640 | 6.2780 |
| Tb927.3.3770 | 2154.1485 | 421.9494 | 2850.2917 | 125.0439 | 95.5809 | 110.2204 | 4.0360 | 6.2780 |
| Tb927.8.4840 | 244.9596 | 227.2035 | 219.4026 | 27.2983 | 20.2884 | 50.4491 | 2.8114 | 6.2515 |
| Tb927.6.1200 | 104.7156 | 127.3338 | 137.8547 | 2.6418 | 11.7222 | 12.0639 | 3.7979 | 6.2192 |
| Tb927.3.3060 | 9.3496 | 14.9805 | 5.8248 | 92.0217 | 99.6386 | 106.1077 | -3.3385 | 6.2089 |
| Tb927.7.2620 | 1116.3426 | 474.3810 | 454.3381 | 49.3131 | 77.9976 | 99.8015 | 3.1699 | 6.2025 |
| Tb927.6.1000 | 80.4066 | 137.3208 | 67.9565 | 11.8880 | 14.8782 | 10.6930 | 2.9295 | 6.1898 |
| Tb927.9.13860 | 826.5049 | 414.4592 | 353.3740 | 78.3726 | 42.3802 | 26.5955 | 3.4387 | 6.1643 |
| Tb927.9.4755 | 1553.9040 | 464.3940 | 2230.9163 | 37.8654 | 35.1666 | 125.8486 | 4.4152 | 6.1503 |
| Tb927.11.13210 | 6615.7791 | 2374.4017 | 3376.4695 | 464.9519 | 550.0411 | 680.5148 | 2.8667 | 6.1372 |
| Tb927.6.1130 | 265.5287 | 214.7198 | 147.5628 | 3.5224 | 18.4850 | 17.8217 | 3.9736 | 6.1355 |
| Tb927.4.1430 | 1250.9769 | 1535.4964 | 897.0264 | 196.8120 | 229.0335 | 329.2902 | 2.2851 | 6.0936 |
| Tb927.2.3730 | 921.8709 | 1415.6527 | 2628.9475 | 100.3873 | 200.1789 | 227.8436 | 3.2320 | 6.0724 |
| Tb927.8.5190 | 1034.0661 | 1712.7651 | 279.5926 | 55.0369 | 85.2113 | 64.7065 | 3.8840 | 6.0588 |
| Tb927.9.7000 | 2249.5145 | 1325.7700 | 1483.3943 | 338.5871 | 169.5209 | 118.1716 | 3.0148 | 6.0119 |
| Tb927.2.100 | 78.5367 | 37.4511 | 44.6572 | 1.3209 | 4.0577 | 0.8225 | 4.7422 | 6.0051 |
| Tb927.6.2940 | 5914.5588 | 3615.2825 | 3939.5381 | 1259.2447 | 1128.4859 | 886.1499 | 2.0409 | 5.9785 |
| Tb927.9.2800 | 9.3496 | 154.7980 | 69.8982 | 0.4403 | 0.9017 | 1.3709 | 6.3887 | 5.9438 |
| Tb927.10.16420 | 142.1140 | 102.3664 | 161.1541 | 24.2162 | 13.0747 | 8.7738 | 3.1491 | 5.9227 |
| Tb927.11.12430 | 609.5941 | 421.9494 | 302.8920 | 5.7238 | 26.1495 | 42.2237 | 4.1657 | 5.9227 |
| Tb927.9.2855 | 633.9031 | 634.1725 | 632.9667 | 261.5354 | 257.4373 | 236.8916 | 1.3310 | 5.9187 |
| Tb927.6.3660 | 259.9190 | 317.0862 | 159.2125 | 46.2310 | 54.1024 | 44.6913 | 2.3426 | 5.8932 |
| Tb927.11.690 | 768.5374 | 2321.9701 | 1182.4439 | 185.8046 | 220.9181 | 143.3962 | 2.9573 | 5.8921 |
| Tb927.11.15180 | 37.3984 | 34.9544 | 40.7739 | 209.5806 | 183.4973 | 147.7830 | -2.2534 | 5.8618 |
| Tb927.3.3790 | 2070.0021 | 409.4657 | 2788.1600 | 145.7378 | 97.3843 | 95.4147 | 3.9603 | 5.8277 |
| Tb927.9.13820 | 772.2772 | 374.5113 | 332.0163 | 73.0890 | 45.5362 | 23.5795 | 3.3818 | 5.8062 |
| Tb927.7.580 | 5768.7050 | 3320.6669 | 2147.4269 | 617.7344 | 674.9274 | 590.5838 | 2.5771 | 5.7180 |
| Tb927.7.1610 | 1632.4407 | 1825.1184 | 4568.6215 | 366.3257 | 322.8110 | 402.7705 | 2.8779 | 5.7050 |
| Tb927.8.3490 | 465.6102 | 391.9885 | 741.6972 | 112.2753 | 101.8929 | 132.9773 | 2.2039 | 5.6831 |
| Tb927.9.2700 | 478.6997 | 172.2752 | 279.5926 | 22.0148 | 30.6580 | 49.6266 | 3.1830 | 5.6704 |
| Tb927.3.2470 | 3698.7029 | 2259.5516 | 3720.1355 | 84.0964 | 433.7209 | 298.0337 | 3.5684 | 5.6665 |
| Tb927.9.2845 | 594.6347 | 654.1464 | 617.4338 | 261.0952 | 248.4202 | 244.0202 | 1.3080 | 5.6287 |
| Tb927.8.3960 | 93.4960 | 54.9283 | 36.8907 | 5.7238 | 1.3526 | 3.5643 | 4.1222 | 5.5177 |
| Tb927.9.12680 | 362.7646 | 2993.5937 | 840.7196 | 85.4173 | 82.0553 | 57.8520 | 4.2193 | 5.5158 |
| Tb927.11.3950 | 267.3986 | 222.2100 | 229.1106 | 638.4283 | 813.7903 | 689.2886 | -1.5737 | 5.5019 |
| Tb927.7.6260 | 360.8947 | 624.1855 | 495.1120 | 55.9175 | 120.8287 | 84.1733 | 2.5035 | 5.4864 |
| Tb927.7.2790 | 1039.6758 | 2192.1395 | 1537.7596 | 276.0652 | 382.3236 | 351.7730 | 2.2387 | 5.4514 |
| Tb927.7.2970 | 934.9603 | 581.7409 | 394.1480 | 120.2006 | 102.3437 | 132.7031 | 2.4272 | 5.4486 |
| Tb927.4.4280 | 325.3662 | 209.7263 | 102.9056 | 2.2015 | 18.0341 | 9.8705 | 4.4066 | 5.4312 |
| Tb927.4.2470 | 31.7887 | 19.9739 | 27.1826 | 1.3209 | 1.3526 | 0.5484 | 4.6774 | 5.4310 |
| Tb927.5.4730 | 134.6343 | 84.8892 | 155.3292 | 22.4551 | 13.5256 | 8.2254 | 3.0956 | 5.4058 |
| Tb927.10.9300 | 16.8293 | 22.4707 | 42.7155 | 0.4403 | 0.9017 | 0.2742 | 5.7398 | 5.3654 |
| Tb927.2.4680 | 13300.7452 | 1320.7766 | 14000.9901 | 524.8321 | 496.8404 | 463.9126 | 4.2681 | 5.3492 |
| Tb927.3.5830 | 1346.3428 | 2679.0042 | 1683.3807 | 479.9219 | 265.1018 | 253.6165 | 2.5151 | 5.2530 |
| Tb927.6.960 | 72.9269 | 144.8110 | 66.0149 | 8.3656 | 14.4273 | 12.8865 | 2.9833 | 5.2306 |
| Tb927.5.1150 | 719.9194 | 277.1384 | 1889.1920 | 47.1116 | 92.4249 | 39.7561 | 4.0103 | 5.1793 |
| Tb927.6.1650 | 63.5773 | 32.4576 | 46.5988 | 2.6418 | 5.4102 | 5.4836 | 3.3934 | 5.1493 |
| Tb927.10.12980 | 3.7398 | 17.4772 | 9.7081 | 110.9544 | 110.4591 | 89.1085 | -3.3739 | 5.1250 |
| Tb927.9.2861 | 690.0007 | 609.2051 | 617.4338 | 276.9458 | 242.1082 | 248.9555 | 1.3200 | 5.1250 |
| Tb927.10.12390 | 289.8377 | 649.1529 | 471.8126 | 34.7833 | 31.1089 | 89.9311 | 3.1738 | 5.1176 |
| Tb927.11.7270 | 344.0654 | 319.5830 | 316.4833 | 80.5741 | 122.1813 | 96.5114 | 1.7123 | 5.0929 |
| Tb927.10.11800 | 130.8944 | 84.8892 | 25.2410 | 3.0821 | 6.3119 | 5.2094 | 4.0432 | 5.0921 |

| | | | | | | | | |
|---|---|---|---|---|---|---|---|---|
| Tb927.3.1440 | 2101.7907 | 5969.7103 | 7189.8026 | 840.0836 | 413.4325 | 606.4862 | 3.0365 | 5.0807 |
| Tb927.3.4700 | 839.5943 | 609.2051 | 151.4460 | 60.7608 | 26.6003 | 35.0950 | 3.7084 | 5.0669 |
| Tb927.9.2811 | 669.4316 | 604.2116 | 605.7841 | 272.9831 | 260.5932 | 242.3752 | 1.2770 | 5.0174 |
| Tb927.11.9850 | 1.8699 | 2.4967 | 9.7081 | 125.9245 | 136.6086 | 56.4811 | -4.4774 | 5.0149 |
| Tb927.1.3170 | 4287.7279 | 15899.2535 | 7444.1542 | 1438.0047 | 1168.1610 | 924.5351 | 2.9682 | 5.0106 |
| Tb927.6.1030 | 84.1464 | 137.3208 | 62.1317 | 6.1641 | 15.3290 | 11.2414 | 3.1102 | 4.9929 |
| Tb927.9.2853 | 639.5128 | 711.5715 | 621.3170 | 285.3114 | 232.6403 | 249.2297 | 1.3618 | 4.9774 |
| Tb927.9.10010 | 5.6098 | 4.9935 | 17.4745 | 186.2449 | 110.0082 | 87.1893 | -3.7505 | 4.9771 |
| Tb927.9.6460 | 44.8781 | 139.8176 | 106.7889 | 11.0074 | 8.5662 | 13.4348 | 3.1320 | 4.9537 |
| Tb927.11.4780 | 2642.1978 | 846.3956 | 1289.2328 | 243.4833 | 200.1789 | 281.5829 | 2.7200 | 4.9373 |
| Tb927.6.4500 | 413.2525 | 197.2426 | 551.4188 | 15.4103 | 18.4850 | 58.9487 | 3.6405 | 4.9350 |
| Tb927.1.1790 | 2271.9535 | 1155.9916 | 1588.2416 | 397.5867 | 481.5114 | 352.3213 | 2.0270 | 4.9219 |
| Tb927.10.4720 | 274.8783 | 1021.1675 | 192.2199 | 7.9253 | 30.6580 | 36.1918 | 4.3114 | 4.9203 |
| Tb927.6.1640 | 48.6179 | 37.4511 | 38.8323 | 1.3209 | 4.5085 | 4.3869 | 3.5988 | 4.8761 |
| Tb927.2.4060 | 13.0894 | 32.4576 | 25.2410 | 167.3122 | 149.2325 | 117.8974 | -2.6359 | 4.8690 |
| Tb927.3.4510 | 80.4066 | 39.9479 | 106.7889 | 7.4850 | 5.8611 | 11.5156 | 3.1848 | 4.8523 |
| Tb927.10.4710 | 744.2284 | 684.1073 | 908.6761 | 84.0964 | 157.7987 | 212.7637 | 2.3608 | 4.8506 |
| Tb927.7.630 | 712.4397 | 1710.2683 | 578.6014 | 120.2006 | 133.9034 | 181.5072 | 2.7831 | 4.8468 |
| Tb927.2.5800 | 9.3496 | 27.4642 | 29.1242 | 143.9766 | 141.5679 | 161.7662 | -2.7761 | 4.8418 |
| Tb927.9.2885 | 652.6023 | 666.6301 | 578.6014 | 269.4608 | 269.6103 | 240.4559 | 1.2838 | 4.8358 |
| Tb927.11.8270 | 901.3017 | 1215.9134 | 788.2959 | 307.3262 | 305.2277 | 214.1346 | 1.8133 | 4.8260 |
| Tb927.4.4240 | 306.6670 | 177.2687 | 114.5553 | 2.6418 | 22.0918 | 9.3221 | 4.1389 | 4.8144 |
| Tb927.10.7500 | 1019.1067 | 3472.9682 | 3906.5306 | 435.0118 | 330.4755 | 345.1927 | 2.9186 | 4.7837 |
| Tb927.5.2300 | 28.0488 | 17.4772 | 5.8248 | 191.0882 | 129.3949 | 152.7183 | -3.2012 | 4.7826 |
| Tb927.11.7240 | 289.8377 | 367.0211 | 764.9965 | 16.2909 | 64.4720 | 52.9167 | 3.4104 | 4.7718 |
| Tb927.6.1600 | 2705.7751 | 272.1449 | 155.3292 | 23.7759 | 5.4102 | 35.9176 | 5.5864 | 4.7288 |
| Tb927.9.13920 | 779.7569 | 344.5504 | 365.0237 | 81.0143 | 52.2990 | 20.5635 | 3.2781 | 4.7128 |
| Tb927.9.3680 | 3012.4421 | 2539.1867 | 2727.9699 | 841.4044 | 361.5844 | 692.5788 | 2.1269 | 4.6006 |
| Tb927.1.1550 | 26.1789 | 19.9739 | 7.7665 | 114.4768 | 120.8287 | 155.7343 | -2.8610 | 4.5892 |
| Tb927.10.11530 | 9308.4647 | 2262.0483 | 3017.2706 | 626.9806 | 573.0346 | 551.6502 | 3.0581 | 4.5742 |
| Tb927.7.2870 | 16.8293 | 22.4707 | 15.5329 | 0.4403 | 0.4509 | 0.5484 | 5.2245 | 4.4924 |
| Tb927.11.18470 | 44.8781 | 57.4251 | 46.5988 | 3.5224 | 8.5662 | 7.4029 | 2.9250 | 4.4624 |
| Tb927.3.1550 | 7068.2998 | 6151.9724 | 4760.8415 | 1924.9713 | 2346.6916 | 2210.4394 | 1.4719 | 4.4492 |
| Tb927.9.2875 | 723.6593 | 589.2311 | 563.0685 | 258.0131 | 247.9693 | 249.5038 | 1.3128 | 4.4440 |
| Tb927.9.1780 | 28.0488 | 17.4772 | 42.7155 | 0.8806 | 0.9017 | 2.4676 | 4.3238 | 4.4335 |
| Tb927.11.8250 | 564.7160 | 272.1449 | 240.7603 | 42.7087 | 39.6751 | 81.4315 | 2.7157 | 4.4067 |
| Tb927.4.2580 | 7.4797 | 2.4967 | 3.8832 | 87.1785 | 76.1942 | 44.1430 | -3.8633 | 4.3903 |
| Tb927.3.5440 | 3.7398 | 9.9870 | 3.8832 | 88.4994 | 55.9058 | 59.4971 | -3.5875 | 4.3744 |
| Tb927.6.3110 | 69.1871 | 42.4446 | 67.9565 | 203.4165 | 218.6639 | 214.4088 | -1.8152 | 4.3488 |
| Tb927.7.4440 | 633.9031 | 179.7654 | 388.3231 | 17.6118 | 0.4509 | 0.5484 | 6.0222 | 4.3473 |
| Tb927.11.8220 | 1092.0336 | 1121.0372 | 493.1704 | 198.5732 | 150.5850 | 77.5929 | 2.6656 | 4.3340 |
| Tb927.6.1050 | 61.7074 | 119.8436 | 46.5988 | 10.1268 | 10.3696 | 12.6123 | 2.7727 | 4.3317 |
| Tb927.10.12940 | 373.9841 | 524.3158 | 258.2349 | 108.7530 | 55.4550 | 63.8839 | 2.3416 | 4.3042 |
| Tb927.11.4530 | 349.6752 | 2596.6117 | 2337.7052 | 144.4169 | 155.0935 | 169.9916 | 3.4921 | 4.3030 |
| Tb927.5.3320 | 3.7398 | 7.4902 | 5.8248 | 78.3726 | 48.6922 | 56.7553 | -3.4573 | 4.2622 |
| Tb927.11.11260 | 338.4556 | 267.1514 | 174.7454 | 74.4099 | 64.4720 | 49.9008 | 2.0493 | 4.2587 |
| Tb927.11.20100 | 123.4148 | 157.2947 | 104.8472 | 1.7612 | 13.0747 | 14.5315 | 3.7060 | 4.2382 |
| Tb927.11.13410 | 1862.4409 | 1258.3580 | 1075.6550 | 454.8251 | 357.0758 | 257.7292 | 1.9727 | 4.2382 |
| Tb927.5.4380 | 2292.5226 | 2097.2633 | 1931.9075 | 914.0532 | 688.0022 | 569.7461 | 1.5417 | 4.2317 |
| Tb927.8.6860 | 6449.3561 | 9939.5302 | 163.0957 | 78.8129 | 213.2536 | 162.5888 | 5.1860 | 4.2194 |
| Tb927.8.1250 | 33.6586 | 47.4381 | 54.3652 | 0.8806 | 3.1560 | 5.4836 | 3.7964 | 4.2030 |
| Tb927.10.1460 | 22.4390 | 9.9870 | 27.1826 | 0.4403 | 0.4509 | 0.8225 | 5.0764 | 4.2013 |
| Tb927.1.3940 | 906.9115 | 222.2100 | 6374.3240 | 48.4325 | 88.3673 | 105.8335 | 4.9505 | 4.1940 |
| Tb927.3.1220 | 710.5698 | 1213.4166 | 1151.3781 | 262.4160 | 356.6250 | 296.3886 | 1.7478 | 4.1690 |
| Tb927.10.9200 | 33.6586 | 54.9283 | 48.5404 | 188.8867 | 201.5314 | 146.1380 | -1.9759 | 4.1637 |
| Tb927.3.5070 | 901.3017 | 202.2361 | 704.8065 | 5.7238 | 43.2819 | 52.3684 | 4.1554 | 4.1626 |
| Tb927.11.250 | 3.7398 | 7.4902 | 3.8832 | 68.6861 | 41.9294 | 67.7225 | -3.6015 | 4.1615 |
| Tb927.3.3900 | 1067.7247 | 759.0096 | 1135.8451 | 342.5498 | 389.9881 | 311.7427 | 1.5055 | 4.1396 |
| Tb927.11.5650 | 91.6261 | 67.4120 | 31.0658 | 286.1920 | 362.9369 | 327.3710 | -2.3609 | 4.1094 |
| Tb927.6.1020 | 56.0976 | 159.7915 | 77.6646 | 5.2835 | 13.9765 | 13.1606 | 3.1694 | 4.1065 |
| Tb927.10.8400 | 160.8132 | 94.8762 | 174.7454 | 38.7460 | 38.3225 | 29.3373 | 2.0232 | 4.0396 |
| Tb927.10.630 | 115.9351 | 3964.8264 | 8018.8724 | 78.8129 | 120.8287 | 160.3953 | 5.0704 | 4.0396 |
| Tb927.10.3030 | 61.7074 | 82.3925 | 52.4236 | 243.0430 | 196.5721 | 211.3928 | -1.7362 | 3.9997 |
| Tb927.11.15530 | 467.4801 | 182.2622 | 91.2559 | 21.1342 | 8.5662 | 30.9823 | 3.6064 | 3.9673 |
| Tb927.11.4800 | 82.2765 | 62.4186 | 93.1975 | 219.7074 | 260.1424 | 305.9849 | -1.7187 | 3.9420 |
| Tb927.10.5880 | 7.4797 | 14.9805 | 5.8248 | 68.2458 | 67.1771 | 174.1043 | -3.4836 | 3.9093 |
| Tb927.7.5580 | 5218.9484 | 104.8632 | 1731.9211 | 117.5589 | 73.4891 | 43.0463 | 4.9143 | 3.9088 |
| Tb927.1.1700 | 31.7887 | 69.9088 | 64.0733 | 205.6179 | 244.3625 | 230.0370 | -2.0450 | 3.9050 |
| Tb927.11.9560 | 1849.3515 | 1687.7976 | 4708.4178 | 500.1755 | 525.6950 | 562.6174 | 2.3761 | 3.9042 |
| Tb927.6.3820 | 585.2851 | 389.4918 | 906.7345 | 56.3578 | 122.6321 | 145.3154 | 2.5361 | 3.9042 |
| Tb927.11.1130 | 39.2683 | 19.9739 | 15.5329 | 1.7612 | 2.2543 | 1.3709 | 3.8201 | 3.8951 |
| Tb927.9.1670 | 1062.1149 | 649.1529 | 409.6809 | 108.3127 | 144.2731 | 183.9748 | 2.2800 | 3.8823 |
| Tb927.8.7700 | 33.6586 | 14.9805 | 19.4162 | 0.4403 | 1.3526 | 1.6451 | 4.2781 | 3.8823 |
| Tb927.4.4260 | 295.4475 | 192.2491 | 108.7305 | 1.3209 | 22.0918 | 9.5963 | 4.1776 | 3.8645 |
| Tb927.11.13870 | 183.2522 | 2876.2469 | 446.5716 | 39.1863 | 76.1942 | 58.9487 | 4.3295 | 3.8566 |

| | | | | | | | | |
|---|---|---|---|---|---|---|---|---|
| Tb927.11.16780 | 355.2849 | 119.8436 | 240.7603 | 1.3209 | 11.2713 | 24.9504 | 4.2452 | 3.7977 |
| Tb927.2.2530 | 994.7978 | 189.7524 | 5568.5535 | 82.3352 | 115.8693 | 91.5761 | 4.5427 | 3.7766 |
| Tb927.5.4310 | 54.2277 | 17.4772 | 7.7665 | 0.8806 | 0.9017 | 0.2742 | 5.3365 | 3.7713 |
| Tb927.11.18330 | 54.2277 | 39.9479 | 36.8907 | 1.3209 | 6.7628 | 1.6451 | 3.7772 | 3.7612 |
| Tb927.7.4515 | 104.7156 | 122.3404 | 124.2634 | 339.9080 | 338.1400 | 269.2448 | -1.4320 | 3.7606 |
| Tb927.11.5140 | 983.5782 | 1101.0632 | 2211.5002 | 364.1243 | 390.8898 | 298.0337 | 2.0289 | 3.7220 |
| Tb927.11.4130 | 4422.3622 | 2369.4082 | 2120.2442 | 720.7635 | 894.9439 | 807.1860 | 1.8792 | 3.7099 |
| Tb927.10.12460 | 1.8699 | 7.4902 | 11.6497 | 55.9175 | 67.1771 | 112.4138 | -3.4980 | 3.6887 |
| Tb927.10.12720 | 142.1140 | 571.7539 | 332.0163 | 10.5671 | 27.0512 | 56.4811 | 3.4691 | 3.6801 |
| Tb927.10.10200 | 160.8132 | 244.6807 | 106.7889 | 21.1342 | 40.1259 | 38.9336 | 2.3495 | 3.6735 |
| Tb927.7.4320 | 63.5773 | 134.8241 | 135.9131 | 25.9774 | 21.6410 | 12.6123 | 2.4762 | 3.6334 |
| Tb927.10.14180 | 3.7398 | 2.4967 | 5.8248 | 68.6861 | 52.7498 | 33.9983 | -3.6588 | 3.5842 |
| Tb927.4.410 | 67.3171 | 87.3860 | 73.7814 | 275.6249 | 266.0035 | 185.0715 | -1.6728 | 3.5823 |
| Tb927.7.2320 | 63.5773 | 64.9153 | 50.4820 | 150.5810 | 261.9458 | 267.0514 | -1.9273 | 3.5788 |
| Tb927.9.3560 | 3158.2959 | 82.3925 | 289.3007 | 26.4177 | 55.0041 | 36.7401 | 4.9013 | 3.5453 |
| Tb927.10.8980 | 20.5691 | 17.4772 | 15.5329 | 1.3209 | 0.9017 | 1.6451 | 3.7662 | 3.5152 |
| Tb927.11.1290 | 1.8699 | 9.9870 | 5.8248 | 68.2458 | 41.4785 | 70.7384 | -3.4053 | 3.5076 |
| Tb927.11.8950 | 1121.9524 | 731.5454 | 320.3666 | 174.7973 | 80.2519 | 83.0766 | 2.6853 | 3.5076 |
| Tb927.11.4000 | 5.6098 | 7.4902 | 3.8832 | 40.9475 | 47.3396 | 55.3844 | -3.1062 | 3.4981 |
| Tb927.10.2960 | 1.8699 | 2.4967 | 3.8832 | 49.3131 | 80.7027 | 28.2405 | -4.2566 | 3.4824 |
| Tb927.11.14020 | 63.5773 | 12.4837 | 44.6572 | 2.2015 | 4.0577 | 0.8225 | 4.1305 | 3.4820 |
| Tb927.11.6000 | 1.8699 | 47.4381 | 31.0658 | 0.4403 | 0.4509 | 0.2742 | 6.1334 | 3.4794 |
| Tb927.2.1720 | 14.9594 | 52.4316 | 40.7739 | 214.4238 | 189.3584 | 161.7662 | -2.4003 | 3.4697 |
| Tb927.7.1020 | 327.2361 | 696.5910 | 475.6958 | 148.8198 | 156.4461 | 130.2355 | 1.7825 | 3.4675 |
| Tb927.3.790 | 26.1789 | 7.4902 | 5.8248 | 174.7973 | 149.2325 | 72.1093 | -3.3056 | 3.4664 |
| Tb927.9.8320 | 35.5285 | 29.9609 | 13.5913 | 0.4403 | 2.7051 | 0.5484 | 4.4640 | 3.4558 |
| Tb927.11.10800 | 18.6992 | 42.4446 | 40.7739 | 217.5059 | 152.8393 | 123.9294 | -2.2867 | 3.4477 |
| Tb927.9.13110 | 76.6667 | 52.4316 | 56.3069 | 199.0135 | 168.6191 | 191.3777 | -1.5862 | 3.4477 |
| Tb927.10.12780 | 424.4720 | 1957.4458 | 500.9368 | 121.0812 | 138.4120 | 123.1068 | 2.9128 | 3.4460 |
| Tb927.10.12290 | 48.6179 | 27.4642 | 52.4236 | 141.3348 | 157.3478 | 159.0244 | -1.8193 | 3.4294 |
| Tb927.10.3150 | 3.7398 | 4.9935 | 31.0658 | 194.6106 | 168.6191 | 118.7200 | -3.5821 | 3.3812 |
| Tb927.11.20730 | 224.3905 | 364.5243 | 361.1405 | 90.2605 | 115.8693 | 110.4946 | 1.5835 | 3.3798 |
| Tb927.9.10100 | 403.9028 | 751.5194 | 432.9803 | 1758.0994 | 1539.6641 | 1613.5495 | -1.6304 | 3.3727 |
| Tb927.9.8350 | 308.5369 | 701.5845 | 654.3245 | 154.1034 | 162.3072 | 120.3650 | 1.9297 | 3.3611 |
| Tb927.9.13990 | 256.1791 | 322.0797 | 330.0747 | 652.9580 | 691.6090 | 676.4021 | -1.1549 | 3.3236 |
| Tb927.9.10560 | 1862.4409 | 1260.8547 | 646.5580 | 336.3857 | 304.3260 | 276.6477 | 2.0391 | 3.2876 |
| Tb927.10.6370 | 57.9675 | 92.3795 | 93.1975 | 17.1715 | 3.6068 | 11.2414 | 2.9239 | 3.2875 |
| Tb927.4.4480 | 1019.1067 | 1478.0713 | 256.2933 | 176.5584 | 71.2348 | 66.6257 | 3.1307 | 3.2778 |
| Tb927.11.11430 | 20.5691 | 14.9805 | 38.8323 | 226.7521 | 165.0123 | 86.0925 | -2.6722 | 3.2730 |
| Tb927.11.15230 | 50.4879 | 494.3549 | 520.3530 | 0.4403 | 1.8034 | 22.4828 | 5.4161 | 3.2682 |
| Tb927.11.10970 | 13.0894 | 2.4967 | 15.5329 | 112.2753 | 68.9806 | 67.4483 | -2.9602 | 3.2596 |
| Tb927.5.5670 | 67.3171 | 52.4316 | 85.4311 | 3.0821 | 15.3290 | 6.8545 | 3.0291 | 3.2339 |
| Tb927.9.6040 | 22.4390 | 34.9544 | 3.8832 | 0.8806 | 0.4509 | 0.2742 | 5.2948 | 3.2298 |
| Tb927.7.4540 | 74.7968 | 62.4186 | 81.5479 | 173.9167 | 225.8775 | 208.9252 | -1.4719 | 3.2293 |
| Tb927.7.5910 | 41.1383 | 17.4772 | 9.7081 | 128.1260 | 149.6833 | 136.8158 | -2.5904 | 3.2291 |
| Tb927.10.13780 | 332.8459 | 479.3745 | 314.5417 | 143.9766 | 128.9441 | 87.7376 | 1.6433 | 3.2233 |
| Tb927.10.5790 | 13.0894 | 32.4576 | 60.1901 | 3.0821 | 2.2543 | 4.1127 | 3.4700 | 3.2189 |
| Tb927.3.1470 | 29.9187 | 12.4837 | 21.3578 | 0.4403 | 1.8034 | 1.9193 | 3.9191 | 3.2052 |
| Tb927.5.5240 | 37.3984 | 27.4642 | 36.8907 | 3.0821 | 7.6645 | 3.5643 | 2.8471 | 3.2015 |
| Tb927.3.730 | 6473.6651 | 4668.9077 | 1708.6217 | 877.9490 | 779.9763 | 962.6461 | 2.2939 | 3.1925 |
| Tb927.4.3370 | 115.9351 | 162.2882 | 114.5553 | 309.5276 | 334.0823 | 376.7234 | -1.3828 | 3.1850 |
| Tb927.9.8650 | 398.2931 | 297.1123 | 374.7318 | 165.9914 | 118.5744 | 126.3970 | 1.3827 | 3.1840 |
| Tb927.7.5920 | 57.9675 | 89.8827 | 89.3143 | 228.0730 | 205.5891 | 252.7940 | -1.5383 | 3.1838 |
| Tb927.6.4540 | 185.1221 | 217.2166 | 231.0523 | 439.4148 | 496.3895 | 472.6864 | -1.1538 | 3.1729 |
| Tb927.4.4530 | 3.7398 | 24.9674 | 9.7081 | 126.3648 | 108.2048 | 73.4802 | -3.0450 | 3.1477 |
| Tb927.4.2420 | 9.3496 | 22.4707 | 11.6497 | 0.8806 | 0.4509 | 0.5484 | 4.5294 | 3.1413 |
| Tb927.10.310 | 31.7887 | 39.9479 | 27.1826 | 88.4994 | 155.5444 | 207.2801 | -2.1974 | 3.1155 |
| Tb927.5.4280 | 63.5773 | 59.9218 | 71.8398 | 270.3414 | 181.6939 | 166.9756 | -1.6613 | 3.0996 |
| Tb927.11.12910 | 168.2929 | 189.7524 | 295.1256 | 68.6861 | 78.4485 | 52.6426 | 1.7118 | 3.0916 |
| Tb927.4.3130 | 7.4797 | 2.4967 | 3.8832 | 41.3878 | 37.8717 | 47.1590 | -3.1491 | 3.0895 |
| Tb927.7.730 | 635.7730 | 372.0146 | 363.0821 | 176.9987 | 111.8116 | 109.9462 | 1.7830 | 3.0790 |
| Tb927.10.7240 | 1578.2130 | 3203.3201 | 885.3767 | 434.1312 | 386.8322 | 404.6897 | 2.2086 | 3.0190 |
| Tb927.11.8185 | 22.4390 | 2.4967 | 9.7081 | 101.2679 | 107.3031 | 71.8352 | -2.9789 | 3.0141 |
| Tb927.8.3610 | 54.2277 | 17.4772 | 7.7665 | 243.0430 | 200.1789 | 171.0883 | -2.9402 | 2.9977 |
| Tb927.2.3315 | 43.0082 | 62.4186 | 36.8907 | 8.3656 | 11.7222 | 11.7897 | 2.1472 | 2.9955 |
| Tb927.2.4110 | 91.6261 | 152.3013 | 67.9565 | 0.4403 | 13.0747 | 1.6451 | 4.3740 | 2.9910 |
| Tb927.5.3920 | 1209.8386 | 2159.6819 | 1625.1323 | 679.8160 | 511.7185 | 378.9168 | 1.6691 | 2.9897 |
| Tb927.8.6000 | 1707.2375 | 1273.3385 | 1879.4839 | 719.8829 | 450.4025 | 630.8883 | 1.4323 | 2.9864 |
| Tb927.10.14240 | 314.1467 | 347.0471 | 277.6510 | 651.1968 | 654.1882 | 627.0497 | -1.0430 | 2.9631 |
| Tb927.11.6030 | 5.6098 | 12.4837 | 19.4162 | 163.7899 | 54.1024 | 83.3507 | -3.0082 | 2.9629 |
| Tb927.10.14170 | 61.7074 | 57.4251 | 15.5329 | 276.0652 | 197.9246 | 223.1825 | -2.3765 | 2.9572 |
| Tb927.10.13000 | 1505.2861 | 1465.5876 | 2415.3698 | 757.3080 | 610.0046 | 496.8142 | 1.5312 | 2.9503 |
| Tb927.9.3820 | 1462.2779 | 3887.4274 | 3380.3528 | 803.0987 | 856.6213 | 737.8185 | 1.8643 | 2.9395 |
| Tb927.2.4440 | 57.9675 | 47.4381 | 11.6497 | 5.2835 | 1.8034 | 1.0967 | 3.8589 | 2.9233 |
| Tb927.8.630 | 158.9433 | 129.8306 | 102.9056 | 337.7065 | 302.0717 | 349.3054 | -1.3359 | 2.9157 |

| | | | | | | | | |
|---|---|---|---|---|---|---|---|---|
| Tb927.3.3550 | 13.0894 | 9.9870 | 21.3578 | 1.3209 | 0.4509 | 0.2742 | 4.5086 | 2.9043 |
| Tb927.6.4030 | 93.4960 | 77.3990 | 58.2485 | 222.3492 | 186.2024 | 272.2608 | -1.5712 | 2.8887 |
| Tb927.10.9320 | 1.8699 | 4.9935 | 1.9416 | 18.9327 | 106.4014 | 45.2397 | -4.3262 | 2.8781 |
| Tb927.10.4230 | 57.9675 | 122.3404 | 157.2709 | 392.3032 | 436.8769 | 395.6418 | -1.8611 | 2.8691 |
| Tb927.1.650 | 3.7398 | 2.4967 | 19.4162 | 56.7981 | 137.5103 | 88.0118 | -3.4349 | 2.8622 |
| Tb927.8.870 | 39.2683 | 82.3925 | 50.4820 | 184.0435 | 169.5209 | 231.4079 | -1.7774 | 2.8622 |
| Tb927.11.7100 | 37.3984 | 54.9283 | 31.0658 | 134.7304 | 114.0659 | 169.7174 | -1.7747 | 2.8534 |
| Tb927.11.155 | 166.4229 | 79.8957 | 159.2125 | 466.2728 | 392.6933 | 404.9639 | -1.6342 | 2.8517 |
| Tb927.10.16100 | 312.2767 | 1353.2342 | 1407.6713 | 216.1850 | 152.8393 | 186.9908 | 2.4662 | 2.8473 |
| Tb927.7.3030 | 751.7081 | 1268.3450 | 454.3381 | 229.8342 | 228.5826 | 220.1666 | 1.8656 | 2.8420 |
| Tb927.9.2220 | 50.4879 | 14.9805 | 29.1242 | 122.4021 | 143.8222 | 161.2179 | -2.1585 | 2.8365 |
| Tb927.8.5570 | 22.4390 | 9.9870 | 9.7081 | 0.8806 | 0.9017 | 0.8225 | 4.0306 | 2.8252 |
| Tb927.7.220 | 37.3984 | 42.4446 | 21.3578 | 121.5215 | 99.6386 | 146.6863 | -1.8715 | 2.8250 |
| Tb927.5.1470 | 2954.4745 | 2249.5646 | 5978.2344 | 956.7618 | 1151.0286 | 966.4846 | 1.8631 | 2.8022 |
| Tb927.10.2980 | 95.3660 | 84.8892 | 58.2485 | 250.9684 | 196.5721 | 215.2313 | -1.4755 | 2.7940 |
| Tb927.1.4890 | 22.4390 | 12.4837 | 11.6497 | 1.7612 | 0.4509 | 0.5484 | 4.1163 | 2.7884 |
| Tb927.9.8520 | 546.0168 | 259.6612 | 535.8859 | 81.4546 | 161.8563 | 111.8655 | 1.9189 | 2.7872 |
| Tb927.7.7130 | 676.9113 | 928.7880 | 1440.6788 | 371.1690 | 324.6144 | 334.4996 | 1.5642 | 2.7729 |
| Tb927.3.2950 | 147.7237 | 112.3534 | 71.8398 | 32.1416 | 9.4679 | 9.3221 | 2.7094 | 2.7726 |
| Tb927.11.8940 | 1297.7249 | 409.4657 | 3104.6433 | 112.7156 | 233.0912 | 277.1960 | 2.9493 | 2.7402 |
| Tb927.10.800 | 991.0579 | 1545.4833 | 1489.2192 | 597.0405 | 427.4090 | 562.6174 | 1.3424 | 2.7319 |
| Tb927.3.930 | 13.0894 | 7.4902 | 15.5329 | 0.8806 | 0.4509 | 0.2742 | 4.5586 | 2.7306 |
| Tb927.11.16610 | 14.9594 | 22.4707 | 3.8832 | 0.4403 | 0.4509 | 0.5484 | 4.8143 | 2.7294 |
| Tb927.9.6270 | 28.0488 | 22.4707 | 48.5404 | 5.7238 | 5.8611 | 2.1934 | 2.8724 | 2.7187 |
| Tb927.1.3860 | 1000.4075 | 2669.0173 | 1475.6279 | 595.7196 | 310.1871 | 368.7721 | 2.0127 | 2.7159 |
| Tb927.4.3730 | 1688.5383 | 1128.5274 | 33.0075 | 84.0964 | 51.8481 | 28.2405 | 4.1183 | 2.7110 |
| Tb927.10.8660 | 11.2195 | 12.4837 | 7.7665 | 0.4403 | 0.4509 | 0.2742 | 4.7919 | 2.6800 |
| Tb927.10.4840 | 22.4390 | 12.4837 | 3.8832 | 0.4403 | 0.4509 | 0.2742 | 5.0973 | 2.6799 |
| Tb927.3.5400 | 44.8781 | 17.4772 | 62.1317 | 195.4911 | 205.1383 | 144.2187 | -2.1161 | 2.6775 |
| Tb927.11.14230 | 755.4479 | 883.8467 | 339.7827 | 185.8046 | 165.9140 | 215.7797 | 1.8011 | 2.6771 |
| Tb927.10.11590 | 29.9187 | 7.4902 | 29.1242 | 2.2015 | 2.7051 | 1.6451 | 3.3728 | 2.6771 |
| Tb927.8.520 | 41.1383 | 164.7850 | 54.3652 | 0.4403 | 7.2137 | 9.3221 | 3.9249 | 2.6771 |
| Tb927.11.640 | 284.2279 | 227.2035 | 238.8187 | 462.3101 | 717.7585 | 677.2247 | -1.3067 | 2.6678 |
| Tb927.4.1100 | 89.7562 | 189.7524 | 132.0299 | 19.3730 | 0.4509 | 8.7738 | 3.8462 | 2.6474 |
| Tb927.8.1280 | 181.3823 | 187.2557 | 264.0597 | 619.9359 | 448.1482 | 503.1204 | -1.3111 | 2.6360 |
| Tb927.11.2910 | 3.7398 | 34.9544 | 29.1242 | 132.5289 | 223.1724 | 132.9773 | -2.8638 | 2.5942 |
| Tb927.10.1800 | 572.1957 | 337.0602 | 2568.7574 | 154.9840 | 174.4802 | 136.2675 | 2.9011 | 2.5788 |
| Tb927.10.11750 | 1295.8550 | 4971.0134 | 2291.1064 | 666.1669 | 650.5814 | 688.1919 | 2.0934 | 2.5708 |
| Tb927.10.9060 | 557.2363 | 536.7995 | 700.9232 | 1277.2969 | 1137.0521 | 1193.7799 | -1.0066 | 2.5615 |
| Tb927.4.3800 | 119.6749 | 187.2557 | 174.7454 | 36.1042 | 55.0041 | 64.4323 | 1.6262 | 2.5585 |
| Tb927.11.7800 | 43.0082 | 54.9283 | 31.0658 | 208.7000 | 107.7539 | 141.7511 | -1.8360 | 2.5284 |
| Tb927.8.8215 | 76.6667 | 109.8567 | 91.2559 | 309.9679 | 208.2942 | 220.9891 | -1.4164 | 2.5278 |
| Tb927.8.6038 | 422.6021 | 636.6692 | 497.0536 | 73.5293 | 179.8905 | 184.7973 | 1.8271 | 2.5171 |
| Tb927.9.2250 | 16.8293 | 17.4772 | 60.1901 | 4.8432 | 2.7051 | 3.5643 | 3.0946 | 2.5171 |
| Tb927.4.3920 | 13.0894 | 17.4772 | 15.5329 | 0.8806 | 2.2543 | 1.6451 | 3.2643 | 2.5171 |
| Tb927.8.5110 | 402.0329 | 352.0406 | 516.4698 | 994.1869 | 866.9910 | 884.7790 | -1.1105 | 2.5080 |
| Tb927.1.1720 | 52.3578 | 102.3664 | 71.8398 | 15.8506 | 17.1324 | 4.1127 | 2.6183 | 2.5080 |
| Tb927.5.1650 | 24.3090 | 79.8957 | 36.8907 | 372.4899 | 170.4226 | 173.2818 | -2.3556 | 2.5073 |
| Tb927.11.16150 | 336.5857 | 184.7589 | 97.0808 | 5.7238 | 24.3461 | 44.6913 | 3.0441 | 2.4993 |
| Tb927.11.700 | 222.5206 | 199.7394 | 93.1975 | 530.5559 | 481.9622 | 607.8571 | -1.6536 | 2.4950 |
| Tb927.9.1880 | 114.0652 | 62.4186 | 17.4745 | 0.8806 | 9.9188 | 3.0160 | 3.8202 | 2.4884 |
| Tb927.1.3230 | 20.5691 | 4.9935 | 3.8832 | 107.4321 | 55.0041 | 67.1741 | -2.9363 | 2.4864 |
| Tb927.11.8720 | 145.8538 | 187.2557 | 120.3802 | 394.9449 | 341.2960 | 329.0160 | -1.2362 | 2.4864 |
| Tb927.5.3430 | 28.0488 | 84.8892 | 69.8982 | 241.2819 | 219.1147 | 205.6350 | -1.8738 | 2.4838 |
| Tb927.11.12320 | 1.8699 | 17.4772 | 25.2410 | 0.4403 | 0.4509 | 0.5484 | 4.9343 | 2.4818 |
| Tb927.5.1620 | 24.3090 | 82.3925 | 13.5913 | 219.2671 | 267.3560 | 222.9084 | -2.5775 | 2.4771 |
| Tb927.9.15320 | 13.0894 | 22.4707 | 3.8832 | 0.8806 | 0.4509 | 0.2742 | 4.6547 | 2.4596 |
| Tb927.7.2710 | 6382.0390 | 1900.0207 | 3225.0235 | 918.4561 | 1082.0480 | 1050.1095 | 1.9155 | 2.4510 |
| Tb927.9.10890 | 1598.7821 | 1108.5535 | 1638.7236 | 738.3753 | 605.0452 | 638.2911 | 1.1336 | 2.4344 |
| Tb927.9.6210 | 9.3496 | 4.9935 | 34.9491 | 1.3209 | 0.4509 | 0.5484 | 4.4401 | 2.4204 |
| Tb927.5.1730 | 35.5285 | 27.4642 | 46.5988 | 0.8806 | 0.9017 | 6.8545 | 3.6226 | 2.4124 |
| Tb927.6.2780 | 5.6098 | 44.9414 | 9.7081 | 140.4542 | 155.5444 | 128.5904 | -2.8488 | 2.4062 |
| Tb927.3.1210 | 1297.7249 | 237.1905 | 679.5655 | 140.4542 | 160.0529 | 145.5896 | 2.3124 | 2.4062 |
| Tb927.9.2730 | 43.0082 | 12.4837 | 3.8832 | 143.9766 | 194.3178 | 124.2036 | -2.9497 | 2.4036 |
| Tb927.8.4490 | 2844.1492 | 44.9414 | 563.0685 | 40.9475 | 95.1301 | 76.7704 | 4.0198 | 2.4008 |
| Tb927.9.1520 | 57.9675 | 84.8892 | 83.4895 | 185.8046 | 208.7451 | 166.7015 | -1.3141 | 2.3816 |
| Tb927.9.760 | 13.0894 | 19.9739 | 9.7081 | 1.3209 | 1.8034 | 0.5484 | 3.5777 | 2.3736 |
| Tb927.8.1810 | 5658.3797 | 89.8827 | 3395.8857 | 256.2519 | 213.2536 | 193.5711 | 3.7857 | 2.3720 |
| Tb927.3.5180 | 13.0894 | 134.8241 | 135.9131 | 14.0895 | 2.2543 | 7.1287 | 3.5946 | 2.3599 |
| Tb927.1.740 | 218.7807 | 264.6547 | 232.9939 | 447.7804 | 559.0581 | 458.1548 | -1.0336 | 2.3535 |
| Tb927.2.3750 | 35.5285 | 19.9739 | 5.8248 | 105.6709 | 161.4055 | 89.1085 | -2.5341 | 2.3491 |
| Tb927.10.9100 | 29.9187 | 79.8957 | 17.4745 | 0.4403 | 5.4102 | 4.1127 | 3.6628 | 2.3450 |
| Tb927.11.9810 | 1705.3676 | 4801.2350 | 574.7182 | 458.7878 | 351.6656 | 303.7915 | 2.6678 | 2.3322 |
| Tb927.10.16180 | 110.3253 | 57.4251 | 85.4311 | 202.9762 | 243.9117 | 228.9403 | -1.4086 | 2.3279 |
| Tb927.11.11220 | 147.7237 | 127.3338 | 159.2125 | 5.7238 | 39.2242 | 28.2405 | 2.5685 | 2.3228 |

| | | | | | | | | |
|---|---|---|---|---|---|---|---|---|
| Tb927.6.1190 | 162.6831 | 99.8697 | 149.5044 | 316.5724 | 307.9328 | 335.3222 | -1.2146 | 2.3139 |
| Tb927.4.3090 | 1.8699 | 7.4902 | 7.7665 | 51.5146 | 39.6751 | 29.0631 | -2.8366 | 2.3037 |
| Tb927.4.4790 | 41.1383 | 174.7719 | 145.6212 | 508.5411 | 463.0264 | 538.2154 | -2.0663 | 2.2983 |
| Tb927.10.8810 | 78.5367 | 209.7263 | 99.0224 | 396.7061 | 455.8127 | 420.3180 | -1.7235 | 2.2983 |
| Tb927.5.5410 | 11.2195 | 44.9414 | 1.9416 | 0.8806 | 0.9017 | 0.2742 | 4.8504 | 2.2983 |
| Tb927.9.13970 | 22.4390 | 7.4902 | 5.8248 | 0.8806 | 0.4509 | 0.5484 | 4.2711 | 2.2946 |
| Tb927.11.12650 | 1136.9117 | 2.4967 | 365.0237 | 32.5819 | 17.5833 | 10.1447 | 4.6425 | 2.2944 |
| Tb927.10.15740 | 63.5773 | 516.8256 | 660.1493 | 82.3352 | 41.0277 | 41.1270 | 2.9151 | 2.2902 |
| Tb927.11.5640 | 228.1303 | 6254.3389 | 5533.6045 | 374.2511 | 371.9540 | 435.1237 | 3.3464 | 2.2896 |
| Tb927.11.340 | 127.1546 | 134.8241 | 114.5553 | 231.5954 | 280.4308 | 281.0345 | -1.0767 | 2.2832 |
| Tb927.6.1680 | 43.0082 | 57.4251 | 62.1317 | 202.5359 | 144.7239 | 121.1876 | -1.5285 | 2.2820 |
| Tb927.11.9860 | 48.6179 | 17.4772 | 62.1317 | 190.6479 | 182.5956 | 132.9773 | -1.9674 | 2.2788 |
| Tb927.3.700 | 18.6992 | 1393.1821 | 2003.7473 | 28.6192 | 90.1707 | 80.8831 | 4.0961 | 2.2708 |
| Tb927.1.4220 | 1260.3265 | 709.0747 | 1219.3346 | 447.3401 | 432.3683 | 264.8579 | 1.4793 | 2.2648 |
| Tb927.11.7600 | 3.7398 | 14.9805 | 13.5913 | 34.3430 | 77.9976 | 96.5114 | -2.7136 | 2.2607 |
| Tb927.7.2990 | 764.7975 | 1243.3775 | 388.3231 | 242.6027 | 218.6639 | 237.9883 | 1.7761 | 2.2538 |
| Tb927.7.1500 | 35.5285 | 89.8827 | 73.7814 | 236.4386 | 245.7151 | 167.7982 | -1.7135 | 2.2351 |
| Tb927.4.2170 | 39.2683 | 267.1514 | 232.9939 | 7.4850 | 13.9765 | 40.0303 | 3.1259 | 2.2338 |
| Tb927.9.9140 | 43.0082 | 337.0602 | 25.2410 | 12.3283 | 6.7628 | 16.4508 | 3.5042 | 2.2330 |
| Tb927.9.12500 | 37.3984 | 64.9153 | 79.6062 | 187.5658 | 162.3072 | 166.1531 | -1.5072 | 2.2252 |
| Tb927.2.5320 | 11.2195 | 22.4707 | 1.9416 | 0.4403 | 0.4509 | 0.2742 | 4.9515 | 2.2222 |
| Tb927.3.3160 | 871.3830 | 107.3599 | 126.2050 | 32.5819 | 36.9700 | 64.9807 | 3.0377 | 2.2066 |
| Tb927.1.1420 | 117.8050 | 69.9088 | 149.5044 | 346.5125 | 334.0823 | 258.8260 | -1.4720 | 2.2044 |
| Tb927.11.11030 | 74.7968 | 1128.5274 | 918.3842 | 92.0217 | 56.3567 | 112.1396 | 3.0249 | 2.2001 |
| Tb927.7.4860 | 24.3090 | 34.9544 | 19.4162 | 84.0964 | 153.7410 | 70.4643 | -1.9803 | 2.1986 |
| Tb927.3.2310 | 147.7237 | 284.6286 | 250.4684 | 82.3352 | 89.2690 | 91.8503 | 1.3710 | 2.1953 |
| Tb927.10.14930 | 52.3578 | 82.3925 | 89.3143 | 172.5958 | 191.1618 | 190.5551 | -1.3108 | 2.1872 |
| Tb927.4.2550 | 127.1546 | 39.9479 | 135.9131 | 403.7509 | 337.2383 | 358.9017 | -1.8531 | 2.1862 |
| Tb927.11.10060 | 37.3984 | 2.4967 | 27.1826 | 151.0213 | 128.0423 | 139.8318 | -2.6212 | 2.1768 |
| Tb927.7.3500 | 125.2847 | 224.7068 | 130.0882 | 55.9175 | 13.5256 | 11.7897 | 2.5650 | 2.1686 |
| Tb927.9.13610 | 489.9192 | 359.5309 | 335.8995 | 912.2920 | 728.5790 | 885.3273 | -1.0908 | 2.1681 |
| Tb927.3.4600 | 3.7398 | 22.4707 | 15.5329 | 70.0070 | 77.0959 | 61.4163 | -2.3499 | 2.1644 |
| Tb927.11.7510 | 482.4395 | 197.2426 | 372.7902 | 77.0517 | 146.9782 | 83.6249 | 1.7768 | 2.1644 |
| Tb927.10.3620 | 89.7562 | 164.7850 | 25.2410 | 16.2909 | 16.2307 | 4.3869 | 2.9258 | 2.1477 |
| Tb927.9.3460 | 160.8132 | 132.3273 | 155.3292 | 67.3652 | 61.7669 | 35.9176 | 1.4472 | 2.1466 |
| Tb927.10.13150 | 317.8865 | 2092.2698 | 6137.4469 | 419.1612 | 277.2748 | 336.1447 | 3.0493 | 2.1466 |
| Tb927.9.7110 | 710.5698 | 379.5048 | 598.0176 | 162.4690 | 198.8263 | 269.2448 | 1.4212 | 2.1269 |
| Tb927.8.7980 | 22.4390 | 29.9609 | 23.2994 | 59.8802 | 108.2048 | 81.4315 | -1.7289 | 2.1269 |
| Tb927.11.12760 | 29.9187 | 44.9414 | 34.9491 | 94.6635 | 89.2690 | 102.5433 | -1.3949 | 2.1186 |
| Tb927.5.2990 | 1630.5708 | 3345.6344 | 1326.1235 | 627.8612 | 653.2865 | 803.0733 | 1.5958 | 2.1068 |
| Tb927.10.6530 | 127.1546 | 329.5700 | 46.5988 | 14.0895 | 21.1901 | 40.0303 | 2.7340 | 2.1040 |
| Tb927.9.10930 | 65.4472 | 77.3990 | 137.8547 | 248.3266 | 275.9222 | 245.6653 | -1.4533 | 2.1034 |
| Tb927.3.4470 | 9.3496 | 12.4837 | 56.3069 | 2.6418 | 3.1560 | 0.8225 | 3.5917 | 2.1034 |
| Tb927.3.5490 | 360.8947 | 199.7394 | 227.1690 | 629.6224 | 642.9169 | 587.5678 | -1.2369 | 2.1009 |
| Tb927.10.6800 | 2150.4087 | 489.3614 | 40.7739 | 42.7087 | 65.8246 | 103.6401 | 3.6588 | 2.0945 |
| Tb927.6.3570 | 108.4554 | 152.3013 | 225.2274 | 421.3627 | 438.2294 | 382.2070 | -1.3531 | 2.0935 |
| Tb927.11.9350 | 22.4390 | 59.9218 | 15.5329 | 125.9245 | 151.0359 | 124.2036 | -2.0561 | 2.0920 |
| Tb927.5.1530 | 43.0082 | 44.9414 | 50.4820 | 98.1859 | 114.5167 | 122.5585 | -1.2762 | 2.0915 |
| Tb927.3.2280 | 80.4066 | 97.3729 | 85.4311 | 157.6257 | 340.3943 | 248.9555 | -1.5069 | 2.0889 |
| Tb927.5.3170 | 13.0894 | 14.9805 | 1.9416 | 102.1485 | 64.0212 | 38.1110 | -2.7838 | 2.0884 |
| Tb927.8.4850 | 110.3253 | 142.3143 | 64.0733 | 309.0873 | 268.2577 | 268.4223 | -1.4225 | 2.0856 |
| Tb927.7.2940 | 16.8293 | 9.9870 | 7.7665 | 0.8806 | 1.3526 | 1.0967 | 3.3844 | 2.0820 |
| Tb927.4.920 | 18.6992 | 42.4446 | 27.1826 | 93.7829 | 91.5232 | 84.1733 | -1.6283 | 2.0738 |
| Tb927.5.1140 | 220.6506 | 5230.6746 | 8634.3646 | 529.6753 | 384.5779 | 501.2011 | 3.3149 | 2.0732 |
| Tb927.10.7190 | 48.6179 | 1223.4036 | 1246.5172 | 36.9848 | 106.4014 | 103.6401 | 3.3493 | 2.0732 |
| Tb927.2.4950 | 185.1221 | 182.2622 | 227.1690 | 338.5871 | 497.7421 | 448.0102 | -1.1102 | 2.0554 |
| Tb927.7.1510 | 3.7398 | 37.4511 | 3.8832 | 213.9835 | 72.1365 | 129.1388 | -3.2378 | 2.0483 |
| Tb927.2.2190 | 452.5208 | 24.9674 | 875.6686 | 29.0595 | 60.4143 | 45.5139 | 3.3261 | 2.0456 |
| Tb927.9.9115 | 112.1952 | 72.4055 | 126.2050 | 282.2293 | 208.2942 | 281.8571 | -1.3078 | 2.0411 |
| Tb927.11.4240 | 2096.1810 | 209.7263 | 2054.2293 | 276.5055 | 212.8028 | 217.6989 | 2.6249 | 2.0407 |
| Tb927.7.5090 | 181.3823 | 344.5504 | 355.3157 | 124.1633 | 103.6963 | 114.8814 | 1.3609 | 2.0379 |
| Tb927.4.1030 | 44.8781 | 77.3990 | 100.9640 | 196.3717 | 207.8434 | 199.3289 | -1.4368 | 2.0279 |
| Tb927.11.9280 | 86.0163 | 137.3208 | 60.1901 | 303.8038 | 235.7963 | 243.4719 | -1.4731 | 2.0198 |
| Tb927.8.2310 | 215.0409 | 229.7003 | 165.0373 | 38.7460 | 81.6045 | 86.3667 | 1.5582 | 2.0187 |
| Tb927.11.4890 | 84.1464 | 32.4576 | 42.7155 | 17.6118 | 9.9188 | 9.5963 | 2.1124 | 2.0187 |
| Tb927.3.630 | 790.9764 | 821.4281 | 2120.2442 | 322.7365 | 446.7957 | 362.1918 | 1.7220 | 2.0041 |
| Tb927.9.9230 | 78.5367 | 42.4446 | 15.5329 | 3.0821 | 10.8205 | 5.7578 | 2.8006 | 1.9913 |
| Tb927.11.2030 | 18.6992 | 37.4511 | 73.7814 | 174.7973 | 146.5273 | 171.3625 | -1.9219 | 1.9909 |
| Tb927.8.5650 | 114.0652 | 139.8176 | 114.5553 | 207.3791 | 352.1165 | 321.8874 | -1.2610 | 1.9848 |
| Tb927.8.4340 | 200.0815 | 32.4576 | 161.1541 | 20.6939 | 31.5597 | 25.2246 | 2.3494 | 1.9756 |
| Tb927.8.3060 | 151.4636 | 99.8697 | 83.4895 | 239.5207 | 290.8004 | 277.4702 | -1.2679 | 1.9720 |
| Tb927.10.10700 | 1123.8223 | 726.5519 | 1143.6116 | 445.1386 | 489.6267 | 502.5720 | 1.0595 | 1.9615 |
| Tb927.5.2810 | 5269.4362 | 5200.7137 | 2159.0766 | 1735.6443 | 1384.5706 | 1306.1937 | 1.5125 | 1.9606 |
| Tb927.11.5630 | 82.2765 | 44.9414 | 23.2994 | 178.3196 | 156.8970 | 195.2162 | -1.8138 | 1.9600 |
| Tb927.5.2590 | 327.2361 | 342.0537 | 279.5926 | 560.4960 | 550.9428 | 588.6645 | -0.8425 | 1.9566 |

| | | | | | | | | |
|---|---|---|---|---|---|---|---|---|
| Tb927.8.2685 | 125.2847 | 87.3860 | 91.2559 | 292.7964 | 303.8751 | 179.3137 | -1.3486 | 1.9545 |
| Tb927.11.14250 | 340.3255 | 289.6221 | 477.6374 | 162.9093 | 105.9505 | 176.0236 | 1.3162 | 1.9526 |
| Tb927.8.1945 | 97.2359 | 232.1970 | 126.2050 | 35.2236 | 57.2584 | 17.8217 | 2.0470 | 1.9512 |
| Tb927.10.13810 | 1295.8550 | 1111.0502 | 1465.9198 | 697.4279 | 611.8080 | 764.1398 | 0.9016 | 1.9485 |
| Tb927.10.15440 | 39.2683 | 127.3338 | 85.4311 | 335.0648 | 222.2707 | 279.1153 | -1.7382 | 1.9464 |
| Tb927.8.5820 | 31.7887 | 52.4316 | 56.3069 | 167.3122 | 174.4802 | 92.1245 | -1.6295 | 1.9446 |
| Tb927.11.11640 | 39.2683 | 4.9935 | 13.5913 | 73.5293 | 159.1512 | 108.0269 | -2.5368 | 1.9393 |
| Tb927.11.7560 | 207.5612 | 192.2491 | 205.8113 | 337.2663 | 412.0799 | 376.9975 | -0.8942 | 1.9393 |
| Tb927.10.12150 | 3.7398 | 57.4251 | 17.4745 | 212.6627 | 137.9611 | 175.4752 | -2.7631 | 1.9379 |
| Tb927.11.7420 | 69.1871 | 104.8632 | 66.0149 | 169.9540 | 269.1594 | 181.5072 | -1.3766 | 1.9325 |
| Tb927.10.2580 | 46.7480 | 74.9023 | 77.6646 | 198.5732 | 206.4908 | 128.5904 | -1.4238 | 1.9306 |
| Tb927.11.14030 | 20.5691 | 4.9935 | 100.9640 | 3.5224 | 3.1560 | 4.6611 | 3.4802 | 1.9265 |
| Tb927.4.2265 | 24.3090 | 19.9739 | 50.4820 | 91.1411 | 106.8522 | 109.3978 | -1.6872 | 1.9256 |
| Tb927.8.920 | 11.2195 | 4.9935 | 9.7081 | 0.8806 | 0.4509 | 0.2742 | 4.0776 | 1.9166 |
| Tb927.3.4180 | 441.3013 | 332.0667 | 306.7753 | 190.2076 | 163.6598 | 116.8007 | 1.2003 | 1.9152 |
| Tb927.6.815 | 503.0086 | 14.9805 | 1196.0352 | 83.2158 | 21.1901 | 22.4828 | 3.7569 | 1.9108 |
| Tb927.10.5070 | 1.8699 | 2.4967 | 7.7665 | 33.9027 | 38.3225 | 20.5635 | -2.9131 | 1.9061 |
| Tb927.9.16950 | 26.1789 | 69.9088 | 31.0658 | 7.0447 | 1.3526 | 9.3221 | 2.8229 | 1.9058 |
| Tb927.10.4880 | 287.9678 | 234.6938 | 304.8336 | 551.6901 | 464.3789 | 554.6662 | -0.9227 | 1.8949 |
| Tb927.3.5110 | 86.0163 | 9.9870 | 19.4162 | 2.6418 | 0.9017 | 6.3061 | 3.5344 | 1.8899 |
| Tb927.11.15375 | 69.1871 | 72.4055 | 95.1392 | 5.7238 | 0.9017 | 20.2893 | 3.1224 | 1.8829 |
| Tb927.3.3360 | 1.8699 | 4.9935 | 5.8248 | 12.7686 | 36.5191 | 73.2061 | -3.2880 | 1.8826 |
| Tb927.11.9700 | 172.0327 | 174.7719 | 133.9715 | 88.0591 | 61.7669 | 66.6257 | 1.1509 | 1.8810 |
| Tb927.6.3040 | 5.6098 | 14.9805 | 50.4820 | 111.8350 | 209.1959 | 111.5913 | -2.6005 | 1.8732 |
| Tb927.10.8860 | 14.9594 | 14.9805 | 1.9416 | 0.4403 | 0.4509 | 0.8225 | 4.1711 | 1.8604 |
| Tb927.11.3220 | 435.6915 | 349.5439 | 465.9877 | 217.0656 | 205.5891 | 241.5526 | 0.9146 | 1.8587 |
| Tb927.6.2160 | 1383.7412 | 1875.0533 | 3294.9217 | 817.6285 | 807.4783 | 904.7941 | 1.3733 | 1.8532 |
| Tb927.8.2510 | 121.5448 | 7.4902 | 34.9491 | 0.8806 | 8.1154 | 4.3869 | 3.6209 | 1.8511 |
| Tb927.10.9810 | 731.1390 | 2209.6167 | 4403.5842 | 731.3306 | 481.0605 | 472.1380 | 2.1243 | 1.8482 |
| Tb927.11.11720 | 1589.4325 | 5530.2837 | 2757.0942 | 1200.2452 | 708.2906 | 995.5477 | 1.7657 | 1.8466 |
| Tb927.11.12380 | 129.0245 | 44.9414 | 135.9131 | 288.3935 | 357.5267 | 312.8394 | -1.6227 | 1.8462 |
| Tb927.3.1920 | 63.5773 | 52.4316 | 44.6572 | 250.5281 | 105.4997 | 141.4769 | -1.6294 | 1.8452 |
| Tb927.6.1720 | 29.9187 | 44.9414 | 33.0075 | 162.0287 | 86.1130 | 85.2700 | -1.6353 | 1.8407 |
| Tb927.7.3700 | 84.1464 | 294.6156 | 244.6436 | 700.9502 | 596.4790 | 716.4324 | -1.6944 | 1.8384 |
| Tb927.1.760 | 991.0579 | 299.6090 | 4203.5978 | 401.5494 | 194.7686 | 172.1851 | 2.8381 | 1.8384 |
| Tb927.7.610 | 26.1789 | 87.3860 | 77.6646 | 256.2519 | 174.9311 | 207.5543 | -1.7468 | 1.8281 |
| Tb927.10.11010 | 65.4472 | 59.9218 | 25.2410 | 150.1407 | 151.4867 | 134.8966 | -1.5387 | 1.8262 |
| Tb927.2.3285 | 54.2277 | 92.3795 | 17.4745 | 7.9253 | 13.0747 | 11.5156 | 2.3269 | 1.8261 |
| Tb927.8.130 | 14.9594 | 34.9544 | 1.9416 | 0.8806 | 1.8034 | 1.0967 | 3.7710 | 1.8261 |
| Tb927.9.12070 | 3.7398 | 2.4967 | 1.9416 | 29.9401 | 42.3802 | 11.2414 | -3.3400 | 1.8102 |
| Tb927.9.7070 | 104.7156 | 69.9088 | 83.4895 | 234.6774 | 222.2707 | 153.8150 | -1.2371 | 1.8091 |
| Tb927.7.7550 | 3.7398 | 24.9674 | 5.8248 | 0.8806 | 0.4509 | 0.8225 | 3.9644 | 1.8054 |
| Tb927.10.8680 | 1020.9766 | 287.1253 | 64.0733 | 96.4247 | 45.0853 | 49.6266 | 2.8446 | 1.8039 |
| Tb927.8.6810 | 72.9269 | 14.9805 | 29.1242 | 0.8806 | 4.9594 | 7.6770 | 3.1053 | 1.7944 |
| Tb927.4.1080 | 37.3984 | 52.4316 | 104.8472 | 201.6553 | 178.9888 | 199.6031 | -1.5733 | 1.7812 |
| Tb927.7.5820 | 3.7398 | 19.9739 | 3.8832 | 52.8354 | 46.4379 | 48.5299 | -2.4790 | 1.7763 |
| Tb927.7.4050 | 207.5612 | 127.3338 | 135.9131 | 369.8481 | 328.6721 | 315.5812 | -1.1033 | 1.7752 |
| Tb927.11.11900 | 1811.9531 | 8089.4443 | 3520.1491 | 1204.2078 | 1391.3334 | 1126.3316 | 1.8503 | 1.7720 |
| Tb927.10.10280 | 29.9187 | 74.9023 | 56.3069 | 1.3209 | 15.3290 | 3.0160 | 3.0412 | 1.7720 |
| Tb927.10.640 | 99.1058 | 57.4251 | 31.0658 | 278.7070 | 180.7922 | 167.2498 | -1.7375 | 1.7677 |
| Tb927.11.4370 | 71.0570 | 24.9674 | 23.2994 | 156.7452 | 163.2089 | 111.0429 | -1.8425 | 1.7666 |
| Tb927.6.2830 | 4326.9963 | 5280.6095 | 289.3007 | 531.4365 | 509.9151 | 477.6216 | 2.7038 | 1.7648 |
| Tb927.7.5390 | 403.9028 | 464.3940 | 363.0821 | 906.1279 | 692.0599 | 713.9648 | -0.9100 | 1.7605 |
| Tb927.11.1890 | 147.7237 | 239.6872 | 75.7230 | 442.4968 | 472.9451 | 433.4786 | -1.5468 | 1.7578 |
| Tb927.3.3260 | 179.5124 | 127.3338 | 139.7963 | 435.0118 | 317.8516 | 261.2936 | -1.1802 | 1.7534 |
| Tb927.9.13330 | 14.9594 | 7.4902 | 21.3578 | 117.5589 | 44.1836 | 47.7073 | -2.2395 | 1.7533 |
| Tb927.2.5010 | 282.3580 | 232.1970 | 232.9939 | 466.7131 | 416.1376 | 455.9614 | -0.8394 | 1.7520 |
| Tb927.9.9860 | 9.3496 | 102.3664 | 137.8547 | 14.0895 | 6.7628 | 13.4348 | 2.8602 | 1.7497 |
| Tb927.3.4740 | 80.4066 | 52.4316 | 56.3069 | 152.3422 | 127.5915 | 146.9605 | -1.1683 | 1.7421 |
| Tb927.10.2250 | 14.9594 | 67.4120 | 42.7155 | 197.6926 | 100.0894 | 205.9092 | -2.0217 | 1.7372 |
| Tb927.9.2060 | 415.1224 | 1800.1510 | 710.6313 | 352.2363 | 180.7922 | 216.6022 | 1.9640 | 1.7303 |
| Tb927.7.5490 | 1.8699 | 4.9935 | 1.9416 | 76.6114 | 21.1901 | 9.5963 | -3.6507 | 1.7193 |
| Tb927.7.7410 | 123.4148 | 59.9218 | 73.7814 | 309.0873 | 275.9222 | 157.3793 | -1.5241 | 1.7193 |
| Tb927.2.2200 | 3.7398 | 7.4902 | 3.8832 | 54.1563 | 27.0512 | 17.5475 | -2.7367 | 1.7122 |
| Tb927.11.19450 | 13.0894 | 9.9870 | 19.4162 | 2.2015 | 3.1560 | 1.9193 | 2.5679 | 1.7113 |
| Tb927.11.16840 | 602.1144 | 2282.0222 | 330.0747 | 228.5133 | 229.9352 | 231.6821 | 2.2188 | 1.7062 |
| Tb927.4.4200 | 1789.5140 | 3243.2679 | 4036.6188 | 1369.7589 | 1220.9108 | 1245.8741 | 1.2411 | 1.7015 |
| Tb927.11.7460 | 510.4883 | 147.3078 | 353.3740 | 77.4920 | 140.6662 | 76.7704 | 1.7800 | 1.7012 |
| Tb927.5.2920 | 5.6098 | 2.4967 | 15.5329 | 0.4403 | 0.4509 | 0.2742 | 4.3907 | 1.7011 |
| Tb927.11.10330 | 22.4390 | 7.4902 | 3.8832 | 65.1637 | 44.6345 | 58.4003 | -2.2957 | 1.7001 |
| Tb927.9.4930 | 289.8377 | 933.7815 | 931.9755 | 217.9462 | 256.0847 | 225.6502 | 1.6228 | 1.6912 |
| Tb927.1.5250 | 5.6098 | 94.8762 | 95.1392 | 4.8432 | 10.3696 | 9.5963 | 2.9744 | 1.6861 |
| Tb927.11.5030 | 119.6749 | 44.9414 | 114.5553 | 338.5871 | 243.4608 | 226.1985 | -1.5264 | 1.6843 |
| Tb927.2.3370 | 13.0894 | 69.9088 | 33.0075 | 0.8806 | 0.9017 | 8.4996 | 3.4587 | 1.6843 |
| Tb927.11.14470 | 218.7807 | 164.7850 | 314.5417 | 442.0565 | 707.8397 | 520.6679 | -1.2565 | 1.6838 |

| | | | | | | | | |
|---|---|---|---|---|---|---|---|---|
| Tb927.11.13320 | 140.2440 | 39.9479 | 71.8398 | 287.9532 | 261.4949 | 236.3432 | -1.6329 | 1.6738 |
| Tb927.10.4570 | 5.6098 | 24.9674 | 19.4162 | 91.5814 | 48.2413 | 66.0774 | -2.0629 | 1.6658 |
| Tb927.11.1840 | 39.2683 | 59.9218 | 33.0075 | 106.1112 | 112.2625 | 98.4306 | -1.2735 | 1.6630 |
| Tb927.8.5050 | 13.0894 | 2.4967 | 3.8832 | 74.4099 | 20.7393 | 41.9495 | -2.7822 | 1.6628 |
| Tb927.3.4780 | 67.3171 | 32.4576 | 67.9565 | 169.0734 | 121.7304 | 146.4121 | -1.3714 | 1.6588 |
| Tb927.11.12570 | 5783.6644 | 37.4511 | 487.3455 | 217.5059 | 127.1406 | 123.6552 | 3.7520 | 1.6568 |
| Tb927.11.16910 | 256.1791 | 531.8061 | 865.9606 | 194.6106 | 165.4632 | 197.4096 | 1.5687 | 1.6535 |
| Tb927.8.6870 | 56.0976 | 232.1970 | 192.2199 | 505.4591 | 538.7697 | 528.8933 | -1.7142 | 1.6490 |
| Tb927.11.7590 | 82.2765 | 69.9088 | 266.0013 | 34.7833 | 30.2072 | 43.5946 | 1.9463 | 1.6386 |
| Tb927.8.6390 | 1.8699 | 2.4967 | 1.9416 | 5.2835 | 35.1666 | 43.0463 | -3.7419 | 1.6369 |
| Tb927.10.6440 | 26.1789 | 104.8632 | 153.3876 | 22.8954 | 0.9017 | 5.4836 | 3.2826 | 1.6344 |
| Tb927.8.3720 | 7.4797 | 19.9739 | 9.7081 | 0.4403 | 2.2543 | 1.3709 | 3.1778 | 1.6307 |
| Tb927.10.15870 | 1.8699 | 2.4967 | 1.9416 | 30.3804 | 21.6410 | 10.6930 | -3.3260 | 1.6231 |
| Tb927.7.1170 | 235.6100 | 144.8110 | 576.6598 | 93.3426 | 111.3608 | 64.1581 | 1.8340 | 1.6231 |
| Tb927.9.4900 | 7017.8120 | 3298.1963 | 1324.1818 | 984.5004 | 1164.1033 | 1071.2214 | 1.8541 | 1.6189 |
| Tb927.6.2060 | 7.4797 | 74.9023 | 27.1826 | 179.6405 | 149.2325 | 200.1514 | -2.2880 | 1.6187 |
| Tb927.8.2970 | 13.0894 | 54.9283 | 1.9416 | 186.2449 | 136.6086 | 148.8798 | -2.7745 | 1.6184 |
| Tb927.10.13740 | 736.7487 | 756.5128 | 1980.4479 | 389.2211 | 459.4195 | 356.9824 | 1.5271 | 1.6086 |
| Tb927.7.7490 | 179.5124 | 99.8697 | 60.1901 | 339.9080 | 274.1188 | 341.3541 | -1.4904 | 1.6078 |
| Tb927.9.15530 | 5.6098 | 2.4967 | 1.9416 | 10.1268 | 36.9700 | 38.9336 | -3.0778 | 1.6006 |
| Tb927.2.4380 | 110.3253 | 64.9153 | 29.1242 | 206.9388 | 239.4031 | 195.4904 | -1.6491 | 1.6004 |
| Tb927.2.3265 | 35.5285 | 107.3599 | 23.2994 | 10.5671 | 14.8782 | 11.5156 | 2.1593 | 1.5961 |
| Tb927.11.6270 | 54.2277 | 142.3143 | 227.1690 | 483.4443 | 385.4796 | 497.6368 | -1.6901 | 1.5900 |
| Tb927.8.3300 | 201.9514 | 212.2231 | 201.9280 | 394.5046 | 354.8216 | 323.2583 | -0.8002 | 1.5854 |
| Tb927.7.6450 | 2769.3524 | 4074.6830 | 1240.6924 | 877.9490 | 1007.2063 | 1008.4342 | 1.4821 | 1.5829 |
| Tb927.6.3410 | 430.0817 | 2751.4098 | 532.0027 | 276.0652 | 249.7727 | 278.8411 | 2.2057 | 1.5781 |
| Tb927.5.590 | 353.4150 | 307.0993 | 429.0970 | 735.2933 | 619.9233 | 623.7596 | -0.8594 | 1.5746 |
| Tb927.11.2130 | 41.1383 | 29.9609 | 97.0808 | 153.2228 | 176.2837 | 187.5391 | -1.6131 | 1.5690 |
| Tb927.10.14330 | 28.0488 | 39.9479 | 15.5329 | 70.4473 | 73.9399 | 94.8663 | -1.5346 | 1.5686 |
| Tb927.10.11110 | 56.0976 | 117.3469 | 83.4895 | 210.0209 | 174.9311 | 208.9252 | -1.2172 | 1.5676 |
| Tb927.9.12950 | 5.6098 | 2.4967 | 1.9416 | 18.0521 | 18.0341 | 34.5467 | -2.7925 | 1.5617 |
| Tb927.3.3500 | 57.9675 | 42.4446 | 21.3578 | 141.7751 | 113.1642 | 94.5921 | -1.5203 | 1.5523 |
| Tb927.11.16540 | 7.4797 | 2.4967 | 9.7081 | 0.4403 | 0.4509 | 0.2742 | 4.1308 | 1.5500 |
| Tb927.8.2540 | 16.8293 | 99.8697 | 122.3218 | 299.8411 | 337.2383 | 330.6611 | -2.0204 | 1.5499 |
| Tb927.7.7170 | 3479.9222 | 1210.9199 | 33.0075 | 228.5133 | 149.2325 | 111.3171 | 3.2721 | 1.5499 |
| Tb927.5.720 | 115.9351 | 32.4576 | 64.0733 | 213.9835 | 180.3413 | 253.8907 | -1.6009 | 1.5494 |
| Tb927.10.9820 | 3.7398 | 2.4967 | 38.8323 | 145.2975 | 88.3673 | 92.6729 | -2.8415 | 1.5475 |
| Tb927.7.4730 | 663.8218 | 2147.1982 | 302.8920 | 211.7821 | 286.7427 | 233.6014 | 2.0879 | 1.5444 |
| Tb927.11.5440 | 130.8944 | 67.4120 | 126.2050 | 308.6471 | 257.8881 | 203.9899 | -1.2411 | 1.5388 |
| Tb927.3.3270 | 239.3498 | 591.7279 | 697.0400 | 150.1407 | 218.2130 | 185.0715 | 1.4647 | 1.5381 |
| Tb927.9.9450 | 200.0815 | 289.6221 | 302.8920 | 598.8017 | 440.4837 | 522.5871 | -0.9799 | 1.5351 |
| Tb927.7.1460 | 14.9594 | 4.9935 | 5.8248 | 1.3209 | 0.4509 | 0.2742 | 3.7162 | 1.5172 |
| Tb927.11.3940 | 181.3823 | 102.3664 | 135.9131 | 333.7439 | 250.2236 | 307.0816 | -1.0818 | 1.5168 |
| Tb927.7.5040 | 102.8456 | 139.8176 | 133.9715 | 234.2371 | 219.1147 | 245.3911 | -0.8951 | 1.5119 |
| Tb927.3.3810 | 78.5367 | 104.8632 | 128.1466 | 144.4169 | 368.7980 | 363.5627 | -1.4935 | 1.5015 |
| Tb927.7.2270 | 312.2767 | 244.6807 | 192.2199 | 471.9966 | 521.1865 | 447.4618 | -0.9426 | 1.5011 |
| Tb927.5.645 | 115.9351 | 1895.0272 | 33.0075 | 110.0738 | 43.2819 | 24.6762 | 3.5212 | 1.5011 |
| Tb927.10.12320 | 224.3905 | 282.1319 | 271.8262 | 409.4747 | 552.2953 | 454.3163 | -0.8646 | 1.4965 |
| Tb927.1.1650 | 231.8702 | 82.3925 | 3.8832 | 9.6865 | 18.4850 | 4.3869 | 3.2937 | 1.4960 |
| Tb927.4.3440 | 18.6992 | 52.4316 | 11.6497 | 6.6044 | 5.8611 | 3.2902 | 2.3881 | 1.4955 |
| Tb927.4.5700 | 14.9594 | 7.4902 | 1.9416 | 0.8806 | 0.4509 | 0.2742 | 3.9721 | 1.4910 |
| Tb927.11.19130 | 13.0894 | 12.4837 | 3.8832 | 0.4403 | 0.4509 | 1.6451 | 3.4660 | 1.4852 |
| Tb927.7.2860 | 7.4797 | 24.9674 | 9.7081 | 2.2015 | 1.3526 | 2.7418 | 2.7054 | 1.4847 |
| Tb927.5.3960 | 697.4804 | 5887.3178 | 3935.6548 | 811.9047 | 972.9415 | 759.4787 | 2.0477 | 1.4845 |
| Tb927.9.1950 | 321.6263 | 194.7459 | 260.1765 | 152.7825 | 90.1707 | 105.8335 | 1.1571 | 1.4844 |
| Tb927.10.7700 | 61.7074 | 157.2947 | 21.3578 | 327.1395 | 348.0588 | 280.2120 | -1.9986 | 1.4808 |
| Tb927.4.4550 | 71.0570 | 7.4902 | 50.4820 | 145.7378 | 229.0335 | 179.3137 | -2.0908 | 1.4805 |
| Tb927.8.5140 | 63.5773 | 47.4381 | 120.3802 | 201.2150 | 251.5762 | 164.7822 | -1.4102 | 1.4796 |
| Tb927.11.10700 | 996.6677 | 129.8306 | 827.1282 | 200.7747 | 142.9205 | 120.9134 | 2.0731 | 1.4796 |
| Tb927.11.10130 | 140.2440 | 92.3795 | 161.1541 | 267.2593 | 237.5997 | 330.3869 | -1.0806 | 1.4726 |
| Tb927.11.14060 | 153.3335 | 167.2817 | 91.2559 | 342.5498 | 266.4543 | 271.7124 | -1.0992 | 1.4682 |
| Tb927.11.930 | 69.1871 | 22.4707 | 7.7665 | 151.4616 | 166.3649 | 127.2195 | -2.1550 | 1.4598 |
| Tb927.2.4780 | 248.6994 | 519.3223 | 755.2885 | 176.1181 | 132.5509 | 234.6981 | 1.4864 | 1.4532 |
| Tb927.8.7170 | 108.4554 | 59.9218 | 40.7739 | 173.9167 | 187.1041 | 173.0076 | -1.3484 | 1.4374 |
| Tb927.10.3170 | 69.1871 | 87.3860 | 102.9056 | 177.8793 | 186.6533 | 150.5248 | -0.9895 | 1.4351 |
| Tb927.8.980 | 76.6667 | 54.9283 | 1.9416 | 0.4403 | 7.6645 | 2.4676 | 3.6641 | 1.4334 |
| Tb927.11.4630 | 50.4879 | 134.8241 | 83.4895 | 361.4825 | 189.8093 | 205.6350 | -1.5000 | 1.4329 |
| Tb927.11.7830 | 87.8863 | 182.2622 | 132.0299 | 238.6401 | 360.2318 | 318.0488 | -1.1940 | 1.4327 |
| Tb927.11.6170 | 24.3090 | 2.4967 | 36.8907 | 3.9627 | 1.3526 | 2.7418 | 2.9931 | 1.4297 |
| Tb927.9.10950 | 143.9839 | 204.7328 | 172.8038 | 395.3852 | 305.6786 | 292.2759 | -0.9323 | 1.4294 |
| Tb927.11.6060 | 76.6667 | 97.3729 | 38.8323 | 17.1715 | 9.0171 | 30.9823 | 1.8859 | 1.4260 |
| Tb927.5.1860 | 29.9187 | 17.4772 | 44.6572 | 142.2154 | 99.1877 | 57.5778 | -1.6877 | 1.4242 |
| Tb927.10.9110 | 5.6098 | 14.9805 | 87.3727 | 255.8116 | 175.8328 | 190.2809 | -2.5214 | 1.4167 |
| Tb927.10.13690 | 46.7480 | 52.4316 | 15.5329 | 12.3283 | 8.1154 | 2.7418 | 2.3145 | 1.4167 |
| Tb927.3.3370 | 7.4797 | 4.9935 | 34.9491 | 58.1190 | 71.2348 | 96.2372 | -2.2344 | 1.4150 |

| | | | | | | | | |
|---|---|---|---|---|---|---|---|---|
| Tb927.10.1750 | 26.1789 | 27.4642 | 21.3578 | 47.1116 | 72.1365 | 72.3835 | -1.3582 | 1.4099 |
| Tb927.11.2810 | 80.4066 | 14.9805 | 48.5404 | 145.7378 | 140.6662 | 207.5543 | -1.7678 | 1.4059 |
| Tb927.10.15880 | 125.2847 | 337.0602 | 221.3442 | 112.7156 | 59.0618 | 77.0446 | 1.4558 | 1.4031 |
| Tb927.11.8990 | 1.8699 | 29.9609 | 15.5329 | 146.1781 | 37.4208 | 94.0438 | -2.5731 | 1.4006 |
| Tb927.4.2390 | 71.0570 | 94.8762 | 93.1975 | 31.7013 | 10.3696 | 37.8368 | 1.6917 | 1.3987 |
| Tb927.4.430 | 3.7398 | 24.9674 | 1.9416 | 56.7981 | 87.0147 | 40.0303 | -2.6309 | 1.3960 |
| Tb927.11.10460 | 78.5367 | 112.3534 | 126.2050 | 206.9388 | 212.8028 | 195.2162 | -0.9576 | 1.3960 |
| Tb927.6.480 | 33.6586 | 112.3534 | 87.3727 | 18.9327 | 28.4038 | 27.1438 | 1.6410 | 1.3960 |
| Tb927.8.6650 | 95.3660 | 22.4707 | 118.4386 | 443.3774 | 210.5485 | 220.7149 | -1.8819 | 1.3959 |
| Tb927.11.400 | 157.0733 | 97.3729 | 62.1317 | 259.7743 | 245.7151 | 246.4879 | -1.2461 | 1.3950 |
| Tb927.8.5020 | 102.8456 | 102.3664 | 71.8398 | 174.3570 | 162.7581 | 203.1674 | -0.9665 | 1.3934 |
| Tb927.10.650 | 26.1789 | 64.9153 | 73.7814 | 212.6627 | 114.5167 | 145.3154 | -1.5232 | 1.3916 |
| Tb927.9.3100 | 71.0570 | 17.4772 | 75.7230 | 176.9987 | 160.5038 | 169.9916 | -1.6164 | 1.3859 |
| Tb927.10.7220 | 908.7814 | 459.4005 | 710.6313 | 409.0344 | 268.2577 | 247.5846 | 1.1697 | 1.3831 |
| Tb927.11.3970 | 302.9271 | 541.7930 | 796.0624 | 155.8646 | 193.4161 | 284.3247 | 1.3720 | 1.3777 |
| Tb927.8.4440 | 99.1058 | 59.9218 | 149.5044 | 201.6553 | 240.3048 | 339.4349 | -1.3361 | 1.3759 |
| Tb927.7.3860 | 56.0976 | 132.3273 | 100.9640 | 283.9905 | 221.8198 | 187.5391 | -1.2664 | 1.3759 |
| Tb927.5.4010 | 1.8699 | 17.4772 | 27.1826 | 166.4316 | 47.3396 | 58.9487 | -2.5560 | 1.3758 |
| Tb927.11.3470 | 271.1385 | 239.6872 | 153.3876 | 387.4599 | 485.1182 | 444.9942 | -0.9887 | 1.3758 |
| Tb927.1.3220 | 39.2683 | 52.4316 | 36.8907 | 0.4403 | 1.8034 | 13.1606 | 3.0367 | 1.3645 |
| Tb927.6.3600 | 602.1144 | 1607.9019 | 217.4609 | 198.1329 | 237.1489 | 203.7158 | 1.9248 | 1.3615 |
| Tb927.10.9030 | 31.7887 | 64.9153 | 44.6572 | 10.1268 | 20.7393 | 4.9352 | 1.9859 | 1.3609 |
| Tb927.11.3030 | 72.9269 | 34.9544 | 50.4820 | 156.7452 | 127.5915 | 99.8015 | -1.2681 | 1.3549 |
| Tb927.7.5900 | 362.7646 | 257.1644 | 108.7305 | 75.2905 | 97.8352 | 94.0438 | 1.4473 | 1.3534 |
| Tb927.10.7150 | 134.6343 | 214.7198 | 234.9355 | 346.9527 | 382.7745 | 414.5602 | -0.9716 | 1.3520 |
| Tb927.7.1830 | 207.5612 | 74.9023 | 91.2559 | 278.2667 | 384.1270 | 318.3230 | -1.3873 | 1.3491 |
| Tb927.7.1200 | 299.1873 | 614.1985 | 497.0536 | 169.0734 | 272.7663 | 180.1363 | 1.1803 | 1.3466 |
| Tb927.8.2000 | 231.8702 | 369.5178 | 310.6585 | 174.7973 | 149.6833 | 165.8789 | 0.8929 | 1.3462 |
| Tb927.11.9000 | 59.8375 | 22.4707 | 21.3578 | 10.5671 | 9.9188 | 3.5643 | 2.1256 | 1.3462 |
| Tb927.11.14360 | 97.2359 | 34.9544 | 40.7739 | 205.1776 | 111.8116 | 190.2809 | -1.5450 | 1.3393 |
| Tb927.3.3980 | 125.2847 | 102.3664 | 203.8696 | 282.6696 | 286.2919 | 354.5148 | -1.0945 | 1.3393 |
| Tb927.3.1620 | 29.9187 | 59.9218 | 21.3578 | 10.5671 | 0.4509 | 0.8225 | 3.2398 | 1.3375 |
| Tb927.9.3870 | 1.8699 | 72.4055 | 29.1242 | 230.7148 | 159.1512 | 202.8932 | -2.5316 | 1.3360 |
| Tb927.10.6020 | 29.9187 | 44.9414 | 83.4895 | 22.8954 | 13.0747 | 13.9832 | 1.6681 | 1.3360 |
| Tb927.9.5620 | 74.7968 | 114.8501 | 149.5044 | 210.9015 | 260.1424 | 243.7461 | -1.0766 | 1.3343 |
| Tb927.11.9110 | 5.6098 | 69.9088 | 3.8832 | 160.2675 | 223.6233 | 133.5257 | -2.7236 | 1.3298 |
| Tb927.6.1570 | 211.3010 | 139.8176 | 184.4535 | 290.5949 | 537.8680 | 332.8546 | -1.1140 | 1.3291 |
| Tb927.7.1790 | 50.4879 | 22.4707 | 1.9416 | 173.0361 | 105.4997 | 118.4458 | -2.4025 | 1.3242 |
| Tb927.3.5320 | 86.0163 | 272.1449 | 87.3727 | 425.3253 | 392.6933 | 451.8487 | -1.5169 | 1.3238 |
| Tb927.11.6870 | 67.3171 | 17.4772 | 64.0733 | 141.7751 | 207.3925 | 115.7040 | -1.6313 | 1.3236 |
| Tb927.11.10110 | 5.6098 | 2.4967 | 3.8832 | 3.0821 | 59.5126 | 51.5458 | -3.2332 | 1.3219 |
| Tb927.6.4590 | 95.3660 | 37.4511 | 60.1901 | 124.6036 | 186.2024 | 171.6367 | -1.3129 | 1.3219 |
| Tb927.9.7820 | 74.7968 | 29.9609 | 100.9640 | 177.8793 | 188.0058 | 174.1043 | -1.3831 | 1.3129 |
| Tb927.5.2440 | 1843.7417 | 2311.9832 | 3442.4845 | 1268.4909 | 1347.6006 | 1338.8211 | 0.9421 | 1.3128 |
| Tb927.5.1145 | 46.7480 | 32.4576 | 36.8907 | 97.3053 | 195.6703 | 61.1421 | -1.6038 | 1.3088 |
| Tb927.9.6320 | 312.2767 | 436.9299 | 213.5777 | 158.9466 | 169.0700 | 118.1716 | 1.1083 | 1.3083 |
| Tb927.10.15320 | 1.8699 | 34.9544 | 3.8832 | 61.2011 | 73.4891 | 119.5425 | -2.6798 | 1.3078 |
| Tb927.7.1760 | 84.1464 | 104.8632 | 95.1392 | 156.7452 | 205.1383 | 165.0564 | -0.8938 | 1.3065 |
| Tb927.8.720 | 18.6992 | 4.9935 | 58.2485 | 143.0960 | 97.8352 | 120.0909 | -2.1266 | 1.3053 |
| Tb927.8.1460 | 110.3253 | 224.7068 | 260.1765 | 553.4513 | 403.9646 | 406.3348 | -1.1975 | 1.3051 |
| Tb927.11.15470 | 508.6184 | 689.1008 | 669.8574 | 385.6987 | 366.9946 | 372.6107 | 0.7300 | 1.3051 |
| Tb927.6.5095 | 52.3578 | 581.7409 | 165.0373 | 61.2011 | 57.2584 | 59.7712 | 2.1624 | 1.3017 |
| Tb927.6.4520 | 3070.4096 | 946.2652 | 267.9430 | 265.4981 | 391.3407 | 322.1615 | 2.1300 | 1.3006 |
| Tb927.3.5340 | 138.3741 | 82.3925 | 71.8398 | 163.3496 | 220.9181 | 350.6763 | -1.3268 | 1.2976 |
| Tb927.11.11435 | 54.2277 | 12.4837 | 3.8832 | 218.8268 | 92.8758 | 80.6089 | -2.4648 | 1.2946 |
| Tb927.5.2820 | 14.9594 | 14.9805 | 7.7665 | 0.8806 | 0.9017 | 3.5643 | 2.7660 | 1.2932 |
| Tb927.6.4450 | 16.8293 | 154.7980 | 79.6062 | 21.1342 | 0.4509 | 6.5803 | 3.1562 | 1.2914 |
| Tb927.10.4350 | 172.0327 | 197.2426 | 194.1616 | 292.7964 | 383.6762 | 300.5013 | -0.7948 | 1.2910 |
| Tb927.8.4150 | 1.8699 | 32.4576 | 48.5404 | 141.7751 | 142.0188 | 124.2036 | -2.3038 | 1.2855 |
| Tb927.6.2480 | 67.3171 | 82.3925 | 11.6497 | 135.1707 | 236.2471 | 223.1825 | -1.8872 | 1.2841 |
| Tb927.2.2160 | 201.9514 | 94.8762 | 147.5628 | 284.4308 | 307.4820 | 337.7898 | -1.0601 | 1.2812 |
| Tb927.10.10240 | 13.0894 | 14.9805 | 3.8832 | 1.3209 | 2.2543 | 1.3709 | 2.6916 | 1.2806 |
| Tb927.10.12030 | 1796.9937 | 147.3078 | 27.1826 | 81.4546 | 78.8993 | 80.6089 | 3.0327 | 1.2783 |
| Tb927.5.4360 | 516.0981 | 149.8045 | 285.4175 | 137.3722 | 120.3778 | 59.7712 | 1.5858 | 1.2783 |
| Tb927.10.2880 | 37.3984 | 79.8957 | 126.2050 | 35.2236 | 20.7393 | 25.2246 | 1.5845 | 1.2774 |
| Tb927.10.5450 | 1.8699 | 17.4772 | 1.9416 | 70.4473 | 22.5427 | 39.7561 | -2.6986 | 1.2760 |
| Tb927.10.10630 | 39.2683 | 2.4967 | 29.1242 | 97.3053 | 143.8222 | 75.1253 | -2.1392 | 1.2726 |
| Tb927.7.4410 | 46.7480 | 24.9674 | 3.8832 | 120.6409 | 103.6963 | 90.7536 | -2.0568 | 1.2723 |
| Tb927.11.4060 | 84.1464 | 37.4511 | 23.2994 | 291.9158 | 128.4932 | 96.7856 | -1.8311 | 1.2723 |
| Tb927.11.8420 | 7.4797 | 2.4967 | 5.8248 | 0.4403 | 0.4509 | 0.2742 | 3.8132 | 1.2691 |
| Tb927.10.6460 | 106.5855 | 94.8762 | 192.2199 | 370.7287 | 256.5355 | 255.2616 | -1.1615 | 1.2659 |
| Tb927.9.1390 | 14.9594 | 4.9935 | 29.1242 | 58.9996 | 81.6045 | 42.7721 | -1.8792 | 1.2651 |
| Tb927.3.4080 | 41.1383 | 49.9348 | 1.9416 | 143.9766 | 122.1813 | 193.8453 | -2.3134 | 1.2632 |
| Tb927.7.4040 | 33.6586 | 2.4967 | 23.2994 | 58.1190 | 94.2283 | 99.5274 | -2.0615 | 1.2615 |
| Tb927.8.5240 | 41.1383 | 49.9348 | 64.0733 | 150.1407 | 120.3778 | 83.6249 | -1.1893 | 1.2615 |

| | | | | | | | | |
|---|---|---|---|---|---|---|---|---|
| Tb927.7.1620 | 147.7237 | 77.3990 | 110.6721 | 193.7300 | 255.6338 | 240.4559 | -1.0329 | 1.2606 |
| Tb927.5.3090 | 39.2683 | 119.8436 | 172.8038 | 360.1616 | 336.7874 | 265.1321 | -1.5365 | 1.2602 |
| Tb927.10.10445 | 22.4390 | 29.9609 | 3.8832 | 62.5219 | 84.7604 | 60.0454 | -1.8968 | 1.2584 |
| Tb927.11.20720 | 5.6098 | 14.9805 | 3.8832 | 0.8806 | 1.3526 | 0.2742 | 3.3148 | 1.2556 |
| Tb927.5.293b | 39.2683 | 97.3729 | 52.4236 | 152.3422 | 135.2560 | 151.0732 | -1.2267 | 1.2532 |
| Tb927.8.5330 | 29.9187 | 47.4381 | 110.6721 | 261.9757 | 156.8970 | 149.4281 | -1.5932 | 1.2501 |
| Tb927.10.7050 | 37.3984 | 22.4707 | 89.3143 | 154.5437 | 119.9270 | 166.9756 | -1.5571 | 1.2494 |
| Tb927.3.1980 | 230.0002 | 302.1058 | 221.3442 | 468.0340 | 388.6356 | 430.4627 | -0.7755 | 1.2469 |
| Tb927.4.1980 | 186.9921 | 139.8176 | 133.9715 | 390.9823 | 266.4543 | 248.4071 | -0.9732 | 1.2416 |
| Tb927.11.9010 | 54.2277 | 19.9739 | 25.2410 | 13.2089 | 9.0171 | 5.2094 | 1.8751 | 1.2404 |
| Tb927.2.4330 | 119.6749 | 207.2296 | 130.0882 | 235.1177 | 369.2489 | 346.0152 | -1.0611 | 1.2402 |
| Tb927.10.5050 | 125.2847 | 227.2035 | 157.2709 | 346.5125 | 302.5226 | 324.3550 | -0.9382 | 1.2399 |
| Tb927.11.140 | 9.3496 | 4.9935 | 3.8832 | 0.4403 | 0.4509 | 0.8225 | 3.3789 | 1.2375 |
| Tb927.11.9880 | 61.7074 | 9.9870 | 50.4820 | 180.5211 | 121.2795 | 111.8655 | -1.7465 | 1.2304 |
| Tb927.7.1550 | 39.2683 | 89.8827 | 97.0808 | 183.6032 | 152.3884 | 186.1682 | -1.2114 | 1.2242 |
| Tb927.11.7010 | 153.3335 | 27.4642 | 163.0957 | 344.7513 | 371.0523 | 393.9967 | -1.6853 | 1.2232 |
| Tb927.8.7740 | 596.5047 | 1772.6869 | 1549.4093 | 667.0475 | 437.7786 | 468.8479 | 1.3159 | 1.2232 |
| Tb927.3.190 | 1.8699 | 9.9870 | 52.4236 | 3.9627 | 0.4509 | 0.2742 | 3.8019 | 1.2229 |
| Tb927.11.10820 | 9.3496 | 24.9674 | 31.0658 | 3.5224 | 8.1154 | 3.0160 | 2.1653 | 1.2202 |
| Tb927.8.5700 | 26.1789 | 67.4120 | 89.3143 | 170.8346 | 189.3584 | 127.7679 | -1.4181 | 1.2196 |
| Tb927.8.4970 | 18.6992 | 17.4772 | 29.1242 | 62.5219 | 54.1024 | 45.5139 | -1.3028 | 1.2196 |
| Tb927.7.3740 | 93.4960 | 144.8110 | 104.8472 | 214.4238 | 205.1383 | 201.5223 | -0.8623 | 1.2185 |
| Tb927.6.4780 | 282.3580 | 309.5960 | 318.4250 | 421.3627 | 677.1817 | 529.1675 | -0.8385 | 1.2185 |
| Tb927.7.2750 | 5.6098 | 14.9805 | 62.1317 | 156.7452 | 112.2625 | 99.5274 | -2.1500 | 1.2167 |
| Tb927.6.1150 | 28.0488 | 44.9414 | 9.7081 | 1.3209 | 8.5662 | 5.2094 | 2.4459 | 1.2167 |
| Tb927.11.4170 | 684.3909 | 599.2181 | 407.7393 | 1145.6485 | 954.0057 | 962.9203 | -0.8567 | 1.2163 |
| Tb927.1.780 | 9.3496 | 49.9348 | 60.1901 | 153.6631 | 130.2966 | 115.9782 | -1.7485 | 1.2153 |
| Tb927.11.12970 | 1.8699 | 9.9870 | 11.6497 | 15.4103 | 45.5362 | 54.5618 | -2.3138 | 1.2040 |
| Tb927.10.10090 | 67.3171 | 22.4707 | 31.0658 | 197.6926 | 76.6451 | 105.0110 | -1.6408 | 1.2040 |
| Tb927.10.9950 | 28.0488 | 12.4837 | 27.1826 | 74.4099 | 56.3567 | 48.8040 | -1.3875 | 1.2033 |
| Tb927.11.10480 | 134.6343 | 329.5700 | 333.9579 | 589.1152 | 582.5025 | 601.8252 | -1.1535 | 1.2030 |
| Tb927.11.10880 | 142.1140 | 169.7785 | 215.5193 | 325.3783 | 320.5567 | 282.9538 | -0.8162 | 1.1967 |
| Tb927.11.2660 | 355.2849 | 117.3469 | 295.1256 | 619.0553 | 670.8698 | 537.6670 | -1.2482 | 1.1885 |
| Tb927.10.7690 | 291.7076 | 17.4772 | 52.4236 | 28.1789 | 11.2713 | 25.2246 | 2.4850 | 1.1885 |
| Tb927.11.10270 | 220.6506 | 132.3273 | 130.0882 | 345.6319 | 323.7127 | 271.1641 | -0.9580 | 1.1879 |
| Tb927.11.3830 | 884.4724 | 2958.6393 | 5570.4952 | 1040.4179 | 928.7579 | 1036.6747 | 1.6470 | 1.1855 |
| Tb927.7.1870 | 222.5206 | 74.9023 | 62.1317 | 307.3262 | 382.3236 | 316.9521 | -1.4816 | 1.1822 |
| Tb927.9.13150 | 5.6098 | 59.9218 | 733.9307 | 35.6639 | 18.0341 | 35.9176 | 3.1572 | 1.1806 |
| Tb927.11.9100 | 684.3909 | 2097.2633 | 1463.9782 | 593.9584 | 629.8421 | 601.5510 | 1.2173 | 1.1801 |
| Tb927.4.3980 | 3212.5236 | 591.7279 | 1032.9395 | 604.9658 | 445.8939 | 470.7671 | 1.6689 | 1.1796 |
| Tb927.8.7030 | 78.5367 | 49.9348 | 83.4895 | 110.9544 | 223.6233 | 150.5248 | -1.1886 | 1.1774 |
| Tb927.11.11160 | 9.3496 | 2.4967 | 9.7081 | 18.9327 | 27.9529 | 43.0463 | -2.0290 | 1.1765 |
| Tb927.11.13660 | 63.5773 | 159.7915 | 38.8323 | 229.3939 | 221.3690 | 287.3407 | -1.5018 | 1.1765 |
| Tb927.9.11820 | 762.9276 | 109.8567 | 269.8846 | 111.8350 | 70.7840 | 137.0900 | 1.8384 | 1.1736 |
| Tb927.7.1300 | 119.6749 | 439.4266 | 207.7529 | 101.7082 | 98.2860 | 91.0278 | 1.3949 | 1.1628 |
| Tb927.2.2240 | 56.0976 | 52.4316 | 46.5988 | 10.5671 | 23.8952 | 2.7418 | 2.0695 | 1.1607 |
| Tb927.9.5490 | 80.4066 | 19.9739 | 31.0658 | 180.0808 | 98.7369 | 123.1068 | -1.6018 | 1.1603 |
| Tb927.1.5060 | 3.7398 | 12.4837 | 5.8248 | 0.8806 | 1.3526 | 0.5484 | 2.9942 | 1.1589 |
| Tb927.9.3540 | 3.7398 | 14.9805 | 60.1901 | 87.1785 | 145.1748 | 136.5417 | -2.2206 | 1.1587 |
| Tb927.9.14170 | 115.9351 | 79.8957 | 122.3218 | 168.6331 | 196.1212 | 255.8100 | -0.9599 | 1.1587 |
| Tb927.8.7370 | 250.5694 | 234.6938 | 199.9864 | 43.5892 | 124.8864 | 114.0589 | 1.2774 | 1.1575 |
| Tb927.2.1860 | 2357.9699 | 2801.3446 | 3013.3874 | 1800.3678 | 1800.7082 | 1796.7018 | 0.5984 | 1.1564 |
| Tb927.11.2560 | 656.3421 | 2297.0027 | 337.8411 | 259.3340 | 362.9369 | 333.6771 | 1.7829 | 1.1519 |
| Tb927.3.2650 | 1161.2207 | 214.7198 | 454.3381 | 188.8867 | 163.6598 | 242.3752 | 1.6220 | 1.1494 |
| Tb927.1.4340 | 828.3748 | 501.8452 | 598.0176 | 361.9228 | 393.1441 | 342.9992 | 0.8136 | 1.1471 |
| Tb927.11.1760 | 20.5691 | 144.8110 | 27.1826 | 22.4551 | 2.7051 | 2.7418 | 2.7870 | 1.1437 |
| Tb927.1.5260 | 3.7398 | 49.9348 | 48.5404 | 4.8432 | 7.2137 | 7.6770 | 2.3644 | 1.1419 |
| Tb927.2.1080 | 258.0490 | 69.9088 | 124.2634 | 328.9006 | 434.1718 | 406.6090 | -1.3669 | 1.1416 |
| Tb927.10.290 | 160.8132 | 232.1970 | 207.7529 | 298.0800 | 416.1376 | 349.5795 | -0.8268 | 1.1416 |
| Tb927.9.7550 | 127.1546 | 174.7719 | 151.4460 | 321.4156 | 247.9693 | 234.6981 | -0.8293 | 1.1412 |
| Tb927.2.3800 | 9.3496 | 7.4902 | 13.5913 | 76.1711 | 33.3631 | 16.9992 | -2.0443 | 1.1363 |
| Tb927.10.4750 | 186.9921 | 119.8436 | 54.3652 | 368.5272 | 271.8646 | 264.0354 | -1.3234 | 1.1329 |
| Tb927.3.3540 | 56.0976 | 124.8371 | 13.5913 | 275.1846 | 179.4396 | 236.8916 | -1.8378 | 1.1321 |
| Tb927.8.2050 | 37.3984 | 54.9283 | 7.7665 | 85.8576 | 141.1171 | 105.8335 | -1.7443 | 1.1288 |
| Tb927.5.3590 | 35.5285 | 24.9674 | 36.8907 | 75.2905 | 55.0041 | 85.8184 | -1.1425 | 1.1204 |
| Tb927.9.7770 | 392.6833 | 2833.8022 | 712.5729 | 400.2285 | 382.7745 | 352.3213 | 1.7942 | 1.1186 |
| Tb927.1.3320 | 82.2765 | 174.7719 | 240.7603 | 336.8260 | 371.9540 | 424.1565 | -1.1875 | 1.1176 |
| Tb927.9.14330 | 1202.3589 | 3899.9111 | 2782.3352 | 1065.9551 | 1173.5712 | 1155.1205 | 1.2155 | 1.1176 |
| Tb927.3.2770 | 278.6182 | 199.7394 | 85.4311 | 586.0331 | 399.0052 | 395.3676 | -1.2918 | 1.1162 |
| Tb927.11.3510 | 587.1551 | 4064.6961 | 728.1059 | 608.9285 | 438.2294 | 395.0934 | 1.8989 | 1.1151 |
| Tb927.9.270 | 5.6098 | 9.9870 | 5.8248 | 1.7612 | 0.4509 | 0.5484 | 2.9696 | 1.1145 |
| Tb927.10.12420 | 3.7398 | 17.4772 | 19.4162 | 86.2979 | 29.3055 | 42.7721 | -1.9742 | 1.1133 |
| Tb927.6.4230 | 56.0976 | 9.9870 | 5.8248 | 4.8432 | 1.3526 | 4.9352 | 2.6920 | 1.1133 |
| Tb927.9.11520 | 46.7480 | 37.4511 | 33.0075 | 96.8650 | 58.1601 | 110.7687 | -1.1806 | 1.1066 |
| Tb927.6.1280 | 349.6752 | 202.2361 | 448.5132 | 688.6220 | 660.9510 | 619.6469 | -0.9747 | 1.1066 |

| | | | | | | | | |
|---|---|---|---|---|---|---|---|---|
| Tb927.8.6770 | 663.8218 | 644.1595 | 209.6945 | 219.7074 | 232.1895 | 162.0404 | 1.3055 | 1.1066 |
| Tb927.11.6740 | 76.6667 | 157.2947 | 145.6212 | 189.7673 | 296.6615 | 346.8377 | -1.1380 | 1.1066 |
| Tb927.10.8370 | 1.8699 | 17.4772 | 27.1826 | 64.7234 | 50.4956 | 68.8192 | -1.9908 | 1.1055 |
| Tb927.8.1020 | 1495.9365 | 119.8436 | 1467.8614 | 189.7673 | 275.4714 | 305.4366 | 2.0008 | 1.1020 |
| Tb927.3.3390 | 11.2195 | 49.9348 | 29.1242 | 73.0890 | 95.1301 | 83.0766 | -1.4955 | 1.1019 |
| Tb927.8.8070 | 411.3825 | 689.1008 | 918.3842 | 394.5046 | 198.3755 | 315.8554 | 1.1514 | 1.1016 |
| Tb927.10.7030 | 1093.9035 | 47.4381 | 223.2858 | 15.4103 | 96.9335 | 111.8655 | 2.6057 | 1.1012 |
| Tb927.10.15120 | 26.1789 | 62.4186 | 50.4820 | 7.0447 | 1.3526 | 19.1926 | 2.3179 | 1.1008 |
| Tb927.11.14290 | 125.2847 | 59.9218 | 695.0984 | 58.9996 | 50.0447 | 91.8503 | 2.1319 | 1.1000 |
| Tb927.11.15010 | 115.9351 | 179.7654 | 176.6870 | 268.1399 | 294.8581 | 263.2128 | -0.8093 | 1.0930 |
| Tb927.1.4800 | 160.8132 | 47.4381 | 64.0733 | 187.5658 | 261.4949 | 256.9067 | -1.3685 | 1.0900 |
| Tb927.8.2450 | 11.2195 | 19.9739 | 73.7814 | 108.7530 | 118.1236 | 133.7999 | -1.7756 | 1.0896 |
| Tb927.10.1900 | 228.1303 | 154.7980 | 56.3069 | 413.8776 | 304.7769 | 418.6729 | -1.3726 | 1.0896 |
| Tb927.10.7790 | 46.7480 | 12.4837 | 85.4311 | 136.9319 | 128.9441 | 191.1035 | -1.6502 | 1.0892 |
| Tb927.2.4470 | 151.4636 | 342.0537 | 368.9070 | 538.0409 | 641.1134 | 634.1784 | -1.0736 | 1.0883 |
| Tb927.8.900 | 1.8699 | 37.4511 | 19.4162 | 95.1038 | 50.9464 | 108.5753 | -2.1362 | 1.0850 |
| Tb927.8.2720 | 1.8699 | 42.4446 | 1.9416 | 85.8576 | 98.2860 | 93.7696 | -2.6173 | 1.0726 |
| Tb927.11.13480 | 1.8699 | 12.4837 | 1.9416 | 58.5593 | 20.2884 | 14.5315 | -2.5763 | 1.0726 |
| Tb927.2.5500 | 5.6098 | 2.4967 | 1.9416 | 14.9700 | 12.6239 | 23.3053 | -2.3206 | 1.0726 |
| Tb927.9.9580 | 121.5448 | 107.3599 | 44.6572 | 214.4238 | 215.5079 | 179.8621 | -1.1580 | 1.0726 |
| Tb927.8.4210 | 215.0409 | 44.9414 | 168.9206 | 437.2133 | 324.6144 | 408.2541 | -1.4435 | 1.0723 |
| Tb927.5.2560 | 14.9594 | 2.4967 | 31.0658 | 119.3200 | 49.5939 | 41.6754 | -2.0985 | 1.0689 |
| Tb927.4.2270 | 132.7644 | 97.3729 | 112.6137 | 168.1928 | 202.8840 | 239.6334 | -0.8306 | 1.0672 |
| Tb927.6.3190 | 71.0570 | 159.7915 | 100.9640 | 247.0057 | 228.1318 | 197.1354 | -1.0255 | 1.0652 |
| Tb927.10.3640 | 143.9839 | 122.3404 | 93.1975 | 271.2219 | 177.6362 | 221.8116 | -0.8994 | 1.0641 |
| Tb927.10.1710 | 59.8375 | 147.3078 | 324.2498 | 629.1821 | 432.8192 | 464.4610 | -1.5220 | 1.0573 |
| Tb927.9.6720 | 93.4960 | 49.9348 | 75.7230 | 87.6188 | 286.7427 | 197.4096 | -1.3793 | 1.0573 |
| Tb927.3.870 | 56.0976 | 119.8436 | 36.8907 | 198.1329 | 130.7475 | 199.0547 | -1.3206 | 1.0509 |
| Tb927.11.5600 | 57.9675 | 52.4316 | 58.2485 | 80.5741 | 108.2048 | 213.0379 | -1.2528 | 1.0504 |
| Tb927.7.290 | 5.6098 | 7.4902 | 1.9416 | 0.4403 | 0.4509 | 0.5484 | 3.3554 | 1.0504 |
| Tb927.7.4220 | 74.7968 | 34.9544 | 11.6497 | 170.3943 | 104.5980 | 110.7687 | -1.6641 | 1.0502 |
| Tb927.10.10600 | 1269.6761 | 761.5063 | 1.9416 | 140.0139 | 36.0683 | 55.1102 | 3.1367 | 1.0494 |
| Tb927.9.16460 | 87.8863 | 94.8762 | 67.9565 | 1.3209 | 25.6986 | 26.5955 | 2.2221 | 1.0491 |
| Tb927.4.170 | 46.7480 | 64.9153 | 46.5988 | 30.3804 | 22.9935 | 22.2086 | 1.0618 | 1.0474 |
| Tb927.11.7200 | 9.3496 | 2.4967 | 3.8832 | 49.3131 | 18.9358 | 12.3381 | -2.3249 | 1.0473 |
| Tb927.11.4230 | 252.4393 | 137.3208 | 69.8982 | 454.8251 | 412.5308 | 281.0345 | -1.3196 | 1.0435 |
| Tb927.9.5770 | 13.0894 | 22.4707 | 23.2994 | 7.9253 | 0.9017 | 0.8225 | 2.6233 | 1.0432 |
| Tb927.11.9440 | 454.3907 | 272.1449 | 201.9280 | 641.0701 | 586.1093 | 596.8899 | -0.9732 | 1.0432 |
| Tb927.11.290 | 59.8375 | 64.9153 | 100.9640 | 139.1333 | 132.1000 | 154.3634 | -0.9127 | 1.0432 |
| Tb927.8.8040 | 415.1224 | 1128.5274 | 885.3767 | 381.2958 | 377.3642 | 394.2709 | 1.0742 | 1.0432 |
| Tb927.11.11600 | 63.5773 | 34.9544 | 9.7081 | 13.6492 | 5.4102 | 1.6451 | 2.3974 | 1.0428 |
| Tb927.7.2560 | 9.3496 | 4.9935 | 3.8832 | 0.8806 | 0.9017 | 0.8225 | 2.8201 | 1.0421 |
| Tb927.9.9090 | 112.1952 | 137.3208 | 205.8113 | 377.7734 | 229.9352 | 294.1952 | -0.9854 | 1.0420 |
| Tb927.11.15000 | 48.6179 | 94.8762 | 71.8398 | 172.5958 | 107.7539 | 166.4273 | -1.0607 | 1.0406 |
| Tb927.11.13160 | 11.2195 | 17.4772 | 17.4745 | 3.0821 | 4.5085 | 0.2742 | 2.5799 | 1.0397 |
| Tb927.6.2090 | 142.1140 | 152.3013 | 114.5553 | 316.1321 | 245.2642 | 188.9100 | -0.8765 | 1.0377 |
| Tb927.11.2050 | 65.4472 | 29.9609 | 40.7739 | 119.3200 | 110.9099 | 75.6737 | -1.1564 | 1.0370 |
| Tb927.9.11030 | 80.4066 | 142.3143 | 31.0658 | 260.6549 | 240.7557 | 174.3785 | -1.4194 | 1.0361 |
| Tb927.7.5230 | 87.8863 | 19.9739 | 190.2783 | 335.5051 | 279.5291 | 376.1750 | -1.7289 | 1.0349 |
| Tb927.11.14280 | 67.3171 | 2.4967 | 104.8472 | 276.0652 | 269.1594 | 243.1977 | -2.1684 | 1.0337 |
| Tb927.4.4230 | 18.6992 | 32.4576 | 97.0808 | 140.4542 | 146.5273 | 148.0572 | -1.5497 | 1.0282 |
| Tb927.7.5870 | 147.7237 | 202.2361 | 52.4236 | 67.8055 | 36.0683 | 44.4172 | 1.4376 | 1.0270 |
| Tb927.10.910 | 198.2116 | 84.8892 | 174.7454 | 395.8255 | 241.6574 | 338.6123 | -1.0879 | 1.0251 |
| Tb927.11.9370 | 71.0570 | 7.4902 | 56.3069 | 219.7074 | 136.6086 | 111.3171 | -1.7835 | 1.0251 |
| Tb927.7.6340 | 186.9921 | 37.4511 | 110.6721 | 337.2663 | 307.0311 | 251.4231 | -1.4127 | 1.0179 |
| Tb927.5.2010 | 1469.7576 | 1580.4377 | 2052.2877 | 2335.3266 | 2910.2583 | 2923.8559 | -0.6790 | 1.0175 |
| Tb927.10.11050 | 48.6179 | 157.2947 | 91.2559 | 288.3935 | 216.8605 | 191.1035 | -1.2353 | 1.0159 |
| Tb927.2.4460 | 100.9757 | 14.9805 | 112.6137 | 277.3861 | 181.6939 | 261.2936 | -1.6496 | 1.0148 |
| Tb927.10.8840 | 276.7482 | 269.6481 | 244.6436 | 405.0717 | 526.5967 | 364.3853 | -0.7121 | 1.0144 |
| Tb927.10.9430 | 102.8456 | 2.4967 | 836.8363 | 39.1863 | 30.6580 | 50.4491 | 2.9696 | 1.0082 |
| Tb927.7.4270 | 3.7398 | 2.4967 | 60.1901 | 160.2675 | 74.8417 | 144.2187 | -2.5050 | 1.0035 |
| Tb927.8.4810 | 265.5287 | 182.2622 | 401.9144 | 608.4882 | 504.5049 | 517.6519 | -0.9381 | 1.0016 |
| Tb927.7.6930 | 1335.1233 | 322.0797 | 106.7889 | 166.8719 | 135.7069 | 164.2338 | 1.9183 | 0.9999 |
| Tb927.3.5370 | 598.3746 | 873.8597 | 702.8648 | 455.7057 | 494.5861 | 393.7225 | 0.6938 | 0.9976 |
| Tb927.6.450 | 29.9187 | 94.8762 | 58.2485 | 18.4924 | 26.6003 | 26.3213 | 1.3477 | 0.9953 |
| Tb927.9.10080 | 33.6586 | 64.9153 | 7.7665 | 126.8051 | 112.7133 | 94.5921 | -1.6647 | 0.9952 |
| Tb927.2.6320 | 44.8781 | 49.9348 | 17.4745 | 119.3200 | 72.5874 | 80.8831 | -1.2876 | 0.9950 |
| Tb927.11.16800 | 52.3578 | 94.8762 | 36.8907 | 0.4403 | 14.4273 | 18.6442 | 2.4506 | 0.9939 |
| Tb927.3.2000 | 57.9675 | 24.9674 | 11.6497 | 118.4395 | 68.0789 | 91.5761 | -1.5496 | 0.9881 |
| Tb927.10.5820 | 35.5285 | 29.9609 | 69.8982 | 154.9840 | 82.9570 | 89.1085 | -1.2656 | 0.9881 |
| Tb927.7.6090 | 5.6098 | 29.9609 | 5.8248 | 34.3430 | 52.2990 | 59.2229 | -1.8565 | 0.9862 |
| Tb927.6.1710 | 1164.9605 | 1677.8107 | 99.0224 | 224.9909 | 268.2577 | 278.2927 | 1.9305 | 0.9828 |
| Tb927.10.3880 | 847.0740 | 344.5504 | 1463.9782 | 365.8854 | 321.0076 | 397.8352 | 1.2923 | 0.9796 |
| Tb927.10.5280 | 69.1871 | 107.3599 | 106.7889 | 182.2823 | 144.2731 | 179.0396 | -0.8396 | 0.9778 |
| Tb927.3.340 | 22.4390 | 9.9870 | 48.5404 | 0.4403 | 1.3526 | 9.8705 | 2.7750 | 0.9762 |

| | | | | | | | | |
|---|---|---|---|---|---|---|---|---|
| Tb927.10.9445 | 20.5691 | 62.4186 | 3.8832 | 149.2601 | 91.9741 | 93.7696 | -1.9636 | 0.9757 |
| Tb927.5.2640 | 78.5367 | 59.9218 | 13.5913 | 114.9171 | 153.2901 | 161.4920 | -1.5004 | 0.9757 |
| Tb927.5.3510 | 5306.8346 | 831.4151 | 3333.7540 | 1030.7315 | 1216.4023 | 1141.9598 | 1.4830 | 0.9757 |
| Tb927.11.11810 | 289.8377 | 209.7263 | 304.8336 | 495.3323 | 394.4967 | 430.7368 | -0.7126 | 0.9747 |
| Tb927.9.9100 | 3.7398 | 9.9870 | 1.9416 | 27.2983 | 13.0747 | 23.3053 | -2.0775 | 0.9736 |
| Tb927.11.8290 | 196.3417 | 74.9023 | 170.8622 | 293.6770 | 270.5120 | 365.2078 | -1.0673 | 0.9728 |
| Tb927.8.3190 | 164.5530 | 52.4316 | 304.8336 | 53.7160 | 76.6451 | 52.0942 | 1.5193 | 0.9728 |
| Tb927.11.4210 | 5.6098 | 4.9935 | 3.8832 | 0.4403 | 0.4509 | 0.8225 | 3.0399 | 0.9720 |
| Tb927.11.11110 | 48.6179 | 59.9218 | 124.2634 | 164.6705 | 145.6256 | 199.6031 | -1.1288 | 0.9710 |
| Tb927.9.1970 | 9.3496 | 27.4642 | 128.1466 | 237.7595 | 194.3178 | 204.5383 | -1.9454 | 0.9675 |
| Tb927.10.4890 | 48.6179 | 67.4120 | 33.0075 | 89.8203 | 89.2690 | 124.7519 | -1.0384 | 0.9672 |
| Tb927.6.3720 | 114.0652 | 97.3729 | 29.1242 | 205.6179 | 158.7004 | 231.6821 | -1.3109 | 0.9660 |
| Tb927.3.2690 | 7.4797 | 4.9935 | 19.4162 | 2.6418 | 2.7051 | 1.3709 | 2.2780 | 0.9660 |
| Tb927.3.4990 | 273.0084 | 84.8892 | 64.0733 | 58.5593 | 55.0041 | 34.2725 | 1.5170 | 0.9630 |
| Tb927.5.3890 | 82.2765 | 52.4316 | 69.8982 | 115.3574 | 113.6150 | 142.2994 | -0.8533 | 0.9624 |
| Tb927.10.9860 | 28.0488 | 29.9609 | 66.0149 | 22.4551 | 5.8611 | 4.1127 | 1.9447 | 0.9604 |
| Tb927.8.4390 | 151.4636 | 54.9283 | 137.8547 | 379.5346 | 186.2024 | 239.6334 | -1.2211 | 0.9523 |
| Tb927.8.1305 | 104.7156 | 69.9088 | 106.7889 | 163.7899 | 221.8198 | 139.8318 | -0.8949 | 0.9455 |
| Tb927.6.1180 | 28.0488 | 62.4186 | 120.3802 | 195.9314 | 146.9782 | 185.3457 | -1.3248 | 0.9433 |
| Tb927.11.3820 | 147.7237 | 179.7654 | 112.6137 | 253.6101 | 269.1594 | 220.1666 | -0.7588 | 0.9433 |
| Tb927.6.4190 | 63.5773 | 57.4251 | 17.4745 | 95.9844 | 162.7581 | 95.9630 | -1.3598 | 0.9424 |
| Tb927.11.1440 | 76.6667 | 207.2296 | 34.9491 | 54.5966 | 11.2713 | 8.4996 | 2.0995 | 0.9414 |
| Tb927.4.4040 | 31.7887 | 17.4772 | 106.7889 | 161.1481 | 122.6321 | 184.5232 | -1.5787 | 0.9377 |
| Tb927.2.4840 | 74.7968 | 99.8697 | 91.2559 | 58.5593 | 10.8205 | 17.2733 | 1.6190 | 0.9373 |
| Tb927.10.8090 | 87.8863 | 4691.3783 | 5409.3411 | 783.2855 | 626.6861 | 642.1296 | 2.3117 | 0.9373 |
| Tb927.7.5160 | 93.4960 | 24.9674 | 19.4162 | 143.0960 | 124.8864 | 127.7679 | -1.5130 | 0.9371 |
| Tb927.9.2140 | 86.0163 | 82.3925 | 46.5988 | 221.9089 | 101.4420 | 143.9445 | -1.1218 | 0.9371 |
| Tb927.11.14080 | 316.0166 | 681.6106 | 613.5505 | 251.8489 | 296.6615 | 306.5333 | 0.9128 | 0.9371 |
| Tb927.4.2990 | 37.3984 | 34.9544 | 93.1975 | 106.1112 | 155.9953 | 122.0101 | -1.2084 | 0.9353 |
| Tb927.7.2070 | 7.4797 | 59.9218 | 58.2485 | 129.8871 | 148.7816 | 108.0269 | -1.6286 | 0.9321 |
| Tb927.10.12660 | 852.6838 | 1303.2994 | 1879.4839 | 840.9641 | 671.3206 | 643.7747 | 0.9044 | 0.9320 |
| Tb927.11.9510 | 173.9026 | 69.9088 | 137.8547 | 214.8641 | 305.2277 | 254.4391 | -1.0154 | 0.9315 |
| Tb927.7.5100 | 132.7644 | 269.6481 | 240.7603 | 73.0890 | 86.5638 | 144.4929 | 1.0769 | 0.9305 |
| Tb927.8.7820 | 3521.0605 | 3800.0414 | 2343.5300 | 1727.2787 | 2098.7223 | 2059.6404 | 0.7153 | 0.9299 |
| Tb927.11.490 | 1.8699 | 24.9674 | 21.3578 | 41.8281 | 87.0147 | 47.7073 | -1.8888 | 0.9239 |
| Tb927.9.14200 | 39.2683 | 92.3795 | 9.7081 | 231.5954 | 114.9676 | 121.4618 | -1.7372 | 0.9239 |
| Tb927.10.15720 | 24.3090 | 69.9088 | 71.8398 | 173.0361 | 112.2625 | 104.4626 | -1.2361 | 0.9239 |
| Tb927.11.2350 | 155.2034 | 426.9429 | 102.9056 | 72.2084 | 121.2795 | 56.7553 | 1.4509 | 0.9239 |
| Tb927.11.17830 | 3.7398 | 4.9935 | 3.8832 | 0.4403 | 0.4509 | 0.5484 | 3.1098 | 0.9239 |
| Tb927.10.11990 | 16.8293 | 2.4967 | 1.9416 | 22.4551 | 27.5021 | 44.9655 | -2.1281 | 0.9214 |
| Tb927.10.8300 | 72.9269 | 62.4186 | 67.9565 | 131.2080 | 114.9676 | 101.1724 | -0.7689 | 0.9193 |
| Tb927.11.18800 | 5.6098 | 7.4902 | 5.8248 | 0.8806 | 1.8034 | 0.5484 | 2.5781 | 0.9173 |
| Tb927.4.1400 | 24.3090 | 12.4837 | 87.3727 | 125.9245 | 125.3372 | 127.4937 | -1.6005 | 0.9159 |
| Tb927.8.4980 | 29.9187 | 17.4772 | 29.1242 | 54.5966 | 55.9058 | 48.2557 | -1.0373 | 0.9117 |
| Tb927.10.14950 | 2421.5472 | 1203.4297 | 2128.0107 | 1196.7228 | 1056.8002 | 980.4678 | 0.8315 | 0.9089 |
| Tb927.4.2360 | 1.8699 | 2.4967 | 21.3578 | 36.1042 | 52.7498 | 27.6922 | -2.1601 | 0.9085 |
| Tb927.9.14410 | 67.3171 | 19.9739 | 176.6870 | 279.1473 | 279.5291 | 241.8268 | -1.5957 | 0.9076 |
| Tb927.5.3550 | 50.4879 | 49.9348 | 87.3727 | 39.1863 | 9.9188 | 18.6442 | 1.4741 | 0.9073 |
| Tb927.11.6250 | 31.7887 | 2.4967 | 38.8323 | 4.4030 | 4.5085 | 7.6770 | 2.1450 | 0.9058 |
| Tb927.11.4270 | 125.2847 | 67.4120 | 184.4535 | 233.7968 | 324.6144 | 227.0211 | -1.0534 | 0.9028 |
| Tb927.11.10340 | 13.0894 | 232.1970 | 27.1826 | 20.2536 | 0.9017 | 19.7410 | 2.7302 | 0.9023 |
| Tb927.5.1380 | 1.8699 | 44.9414 | 102.9056 | 265.9384 | 220.9181 | 175.2010 | -2.1448 | 0.9006 |
| Tb927.7.510 | 149.5936 | 44.9414 | 223.2858 | 409.9150 | 416.1376 | 248.4071 | -1.3586 | 0.8985 |
| Tb927.10.8750 | 7.4797 | 42.4446 | 9.7081 | 47.9922 | 54.5533 | 88.5602 | -1.7097 | 0.8982 |
| Tb927.6.3120 | 3.7398 | 89.8827 | 95.1392 | 251.4087 | 245.7151 | 230.5854 | -1.9501 | 0.8972 |
| Tb927.11.4980 | 1.8699 | 2.4967 | 31.0658 | 114.0365 | 34.2649 | 40.0303 | -2.3966 | 0.8958 |
| Tb927.6.2920 | 7.4797 | 37.4511 | 1.9416 | 56.7981 | 58.1601 | 69.9159 | -2.0116 | 0.8948 |
| Tb927.8.2820 | 1.8699 | 2.4967 | 33.0075 | 97.3053 | 47.3396 | 43.3204 | -2.3165 | 0.8944 |
| Tb927.10.12860 | 20.5691 | 17.4772 | 29.1242 | 68.2458 | 29.3055 | 71.0126 | -1.3223 | 0.8923 |
| Tb927.10.15460 | 65.4472 | 127.3338 | 21.3578 | 189.3270 | 184.8499 | 186.4424 | -1.3965 | 0.8919 |
| Tb927.11.2360 | 269.2686 | 404.4722 | 574.7182 | 204.7373 | 251.5762 | 228.6661 | 0.8659 | 0.8907 |
| Tb927.11.2310 | 215.0409 | 309.5960 | 479.5791 | 586.9137 | 660.5001 | 595.2449 | -0.8755 | 0.8904 |
| Tb927.10.1615 | 14.9594 | 39.9479 | 120.3802 | 223.6700 | 169.0700 | 144.4929 | -1.6137 | 0.8882 |
| Tb927.10.1020 | 20.5691 | 49.9348 | 1.9416 | 118.8797 | 51.3973 | 119.5425 | -2.0157 | 0.8865 |
| Tb927.11.7212 | 102.8456 | 74.9023 | 42.7155 | 174.7973 | 145.6256 | 123.1068 | -1.0074 | 0.8861 |
| Tb927.7.4770 | 78.5367 | 72.4055 | 75.7230 | 123.7230 | 109.1065 | 144.2187 | -0.7339 | 0.8830 |
| Tb927.10.4560 | 9.3496 | 29.9609 | 40.7739 | 100.3873 | 47.3396 | 70.4643 | -1.4508 | 0.8820 |
| Tb927.8.4830 | 5.6098 | 4.9935 | 5.8248 | 8.8059 | 33.8140 | 21.1119 | -1.9508 | 0.8812 |
| Tb927.9.12290 | 284.2279 | 287.1253 | 108.7305 | 535.3992 | 425.6055 | 424.7049 | -1.0281 | 0.8812 |
| Tb927.11.20240 | 164.5530 | 244.6807 | 130.0882 | 116.6783 | 14.8782 | 14.8057 | 1.8824 | 0.8812 |
| Tb927.10.13390 | 28.0488 | 67.4120 | 17.4745 | 18.4924 | 7.6645 | 2.7418 | 1.9667 | 0.8812 |
| Tb927.10.14360 | 16.8293 | 19.9739 | 1.9416 | 62.9622 | 34.7157 | 33.4500 | -1.7736 | 0.8754 |
| Tb927.4.2290 | 119.6749 | 247.1775 | 266.0013 | 445.5789 | 381.4219 | 358.9017 | -0.9077 | 0.8753 |
| Tb927.9.9000 | 383.3337 | 282.1319 | 260.1765 | 536.2798 | 475.1994 | 452.1229 | -0.6597 | 0.8727 |
| Tb927.3.4420 | 327.2361 | 214.7198 | 347.5492 | 209.1403 | 153.2901 | 160.6695 | 0.7685 | 0.8718 |

| | | | | | | | | |
|---|---|---|---|---|---|---|---|---|
| Tb927.11.4670 | 20.5691 | 39.9479 | 1.9416 | 61.2011 | 84.7604 | 73.2061 | -1.8285 | 0.8718 |
| Tb927.11.14740 | 205.6913 | 87.3860 | 15.5329 | 273.4234 | 363.3878 | 373.1590 | -1.7092 | 0.8705 |
| Tb927.10.7980 | 20.5691 | 4.9935 | 64.0733 | 118.4395 | 138.8628 | 60.5938 | -1.8153 | 0.8688 |
| Tb927.11.16410 | 198.2116 | 754.0161 | 34.9491 | 95.9844 | 97.3843 | 58.6745 | 1.9686 | 0.8688 |
| Tb927.9.10070 | 1.8699 | 87.3860 | 15.5329 | 109.1933 | 211.9011 | 158.4761 | -2.2074 | 0.8680 |
| Tb927.5.2430 | 119.6749 | 19.9739 | 19.4162 | 153.2228 | 209.6468 | 143.9445 | -1.6645 | 0.8680 |
| Tb927.6.3420 | 237.4799 | 244.6807 | 308.7169 | 392.7435 | 407.5714 | 385.4971 | -0.5834 | 0.8680 |
| Tb927.6.1950 | 289.8377 | 189.7524 | 176.6870 | 353.5572 | 356.6250 | 372.8848 | -0.7208 | 0.8661 |
| Tb927.11.14040 | 61.7074 | 119.8436 | 271.8262 | 382.1764 | 367.8963 | 329.0160 | -1.2502 | 0.8651 |
| Tb927.10.11090 | 274.8783 | 244.6807 | 234.9355 | 390.9823 | 372.8557 | 344.0959 | -0.5533 | 0.8651 |
| Tb927.2.4650 | 609.5941 | 64.9153 | 378.6150 | 78.3726 | 112.2625 | 152.1699 | 1.6201 | 0.8651 |
| Tb927.4.3530 | 14.9594 | 119.8436 | 34.9491 | 219.2671 | 166.8157 | 129.6872 | -1.6142 | 0.8634 |
| Tb927.9.2560 | 11.2195 | 17.4772 | 1.9416 | 16.7312 | 71.2348 | 32.3532 | -1.9938 | 0.8633 |
| Tb927.11.7370 | 7.4797 | 92.3795 | 42.7155 | 153.2228 | 177.1854 | 123.6552 | -1.6816 | 0.8633 |
| Tb927.5.3990 | 28.0488 | 32.4576 | 93.1975 | 3.9627 | 27.5021 | 2.7418 | 2.1762 | 0.8633 |
| Tb927.11.9670 | 65.4472 | 2.4967 | 54.3652 | 124.6036 | 189.8093 | 129.6872 | -1.8507 | 0.8565 |
| Tb927.10.3780 | 37.3984 | 27.4642 | 203.8696 | 334.1842 | 314.2448 | 208.6510 | -1.6698 | 0.8565 |
| Tb927.10.15280 | 185.1221 | 3363.1116 | 1931.9075 | 585.5928 | 522.9899 | 484.4761 | 1.7822 | 0.8530 |
| Tb927.1.1220 | 3.7398 | 82.3925 | 83.4895 | 248.3266 | 151.0359 | 224.2793 | -1.8823 | 0.8484 |
| Tb927.2.3970 | 93.4960 | 304.6025 | 172.8038 | 400.2285 | 355.7233 | 433.4786 | -1.0632 | 0.8471 |
| Tb927.1.1890 | 4104.4757 | 641.6627 | 697.0400 | 744.0992 | 629.3913 | 370.4172 | 1.6424 | 0.8471 |
| Tb927.10.11980 | 286.0979 | 159.7915 | 143.6796 | 406.3926 | 280.8816 | 415.3828 | -0.9014 | 0.8445 |
| Tb927.11.8300 | 130.8944 | 39.9479 | 219.4026 | 216.6253 | 460.3213 | 347.1119 | -1.3882 | 0.8438 |
| Tb927.1.4690 | 43.0082 | 109.8567 | 21.3578 | 169.0734 | 103.6963 | 183.7006 | -1.4005 | 0.8434 |
| Tb927.8.4380 | 104.7156 | 122.3404 | 36.8907 | 231.5954 | 181.6939 | 162.0404 | -1.1281 | 0.8434 |
| Tb927.11.6790 | 1746.5058 | 1178.4623 | 796.0624 | 778.0019 | 653.7373 | 654.7419 | 0.8348 | 0.8429 |
| Tb927.8.5000 | 33.6586 | 17.4772 | 31.0658 | 53.7160 | 62.2178 | 50.9975 | -1.0056 | 0.8416 |
| Tb927.5.2800 | 39.2683 | 34.9544 | 62.1317 | 83.6561 | 167.2666 | 63.6098 | -1.2006 | 0.8406 |
| Tb927.4.2940 | 13.0894 | 64.9153 | 1.9416 | 119.3200 | 114.0659 | 91.0278 | -2.0383 | 0.8394 |
| Tb927.2.4210 | 192.6018 | 209.7263 | 380.5567 | 461.4295 | 418.8427 | 519.8453 | -0.8377 | 0.8361 |
| Tb927.11.15030 | 149.5936 | 74.9023 | 58.2485 | 220.1477 | 209.1959 | 151.0732 | -1.0336 | 0.8345 |
| Tb927.4.1810 | 16.8293 | 357.0341 | 629.0835 | 65.1637 | 107.7539 | 72.6577 | 2.0300 | 0.8345 |
| Tb927.11.1580 | 100.9757 | 7.4902 | 40.7739 | 1.3209 | 21.6410 | 2.1934 | 2.5788 | 0.8345 |
| Tb927.11.16550 | 213.1709 | 169.7785 | 62.1317 | 329.7812 | 285.8410 | 328.7419 | -1.0860 | 0.8343 |
| Tb927.2.4830 | 239.3498 | 372.0146 | 225.2274 | 593.0779 | 387.2830 | 461.4450 | -0.7879 | 0.8331 |
| Tb927.2.5210 | 1170.5703 | 506.8386 | 19.4162 | 134.7304 | 128.0423 | 125.8486 | 2.1265 | 0.8318 |
| Tb927.2.3920 | 80.4066 | 102.3664 | 42.7155 | 18.4924 | 47.3396 | 30.1598 | 1.2288 | 0.8303 |
| Tb927.1.2370 | 26.1789 | 42.4446 | 33.0075 | 92.0217 | 59.5126 | 53.7393 | -1.0221 | 0.8288 |
| Tb927.11.11080 | 213.1709 | 162.2882 | 118.4386 | 287.5129 | 264.6509 | 270.6157 | -0.7355 | 0.8280 |
| Tb927.11.12070 | 2660.8970 | 754.0161 | 81.5479 | 279.1473 | 305.6786 | 305.7107 | 1.9733 | 0.8276 |
| Tb927.9.5040 | 29.9187 | 7.4902 | 1.9416 | 14.0895 | 72.5874 | 96.7856 | -2.2106 | 0.8260 |
| Tb927.11.7040 | 1.8699 | 44.9414 | 1.9416 | 59.4399 | 120.8287 | 63.3356 | -2.3475 | 0.8249 |
| Tb927.9.12340 | 52.3578 | 39.9479 | 3.8832 | 115.3574 | 112.7133 | 77.5929 | -1.6699 | 0.8237 |
| Tb927.10.8010 | 7.4797 | 39.9479 | 69.8982 | 9.6865 | 5.8611 | 16.7250 | 1.8546 | 0.8237 |
| Tb927.11.11790 | 3.7398 | 62.4186 | 75.7230 | 128.5662 | 209.6468 | 153.2666 | -1.7961 | 0.8197 |
| Tb927.11.3300 | 29.9187 | 97.3729 | 124.2634 | 184.4838 | 156.4461 | 243.1977 | -1.2183 | 0.8183 |
| Tb927.11.3490 | 16.8293 | 2.4967 | 19.4162 | 24.6565 | 62.6686 | 38.1110 | -1.6686 | 0.8183 |
| Tb927.7.6200 | 1.8699 | 2.4967 | 1.9416 | 20.2536 | 12.1730 | 4.1127 | -2.5425 | 0.8182 |
| Tb927.5.3970 | 3.7398 | 82.3925 | 3.8832 | 113.5962 | 128.9441 | 178.4912 | -2.2416 | 0.8172 |
| Tb927.8.595 | 9.3496 | 7.4902 | 3.8832 | 32.1416 | 7.2137 | 40.3045 | -1.9467 | 0.8150 |
| Tb927.5.600 | 11.2195 | 2.4967 | 1.9416 | 0.8806 | 0.9017 | 0.2742 | 2.9886 | 0.8129 |
| Tb927.7.5250 | 24.3090 | 194.7459 | 42.7155 | 297.6397 | 225.8775 | 254.7133 | -1.5797 | 0.8126 |
| Tb927.11.13290 | 9.3496 | 34.9544 | 5.8248 | 45.3504 | 53.6515 | 44.4172 | -1.5498 | 0.8120 |
| Tb927.5.1200 | 183.2522 | 84.8892 | 236.8771 | 338.5871 | 299.3666 | 339.9832 | -0.9493 | 0.8106 |
| Tb927.11.1390 | 626.4234 | 806.4477 | 213.5777 | 275.6249 | 237.1489 | 251.4231 | 1.1065 | 0.8074 |
| Tb927.7.450 | 7.4797 | 74.9023 | 108.7305 | 195.9314 | 216.8605 | 185.3457 | -1.6481 | 0.8066 |
| Tb927.11.7570 | 33.6586 | 44.9414 | 27.1826 | 48.4325 | 73.0382 | 92.3987 | -1.0259 | 0.8051 |
| Tb927.3.5060 | 450.6509 | 359.5309 | 398.0312 | 748.9424 | 512.6202 | 600.4543 | -0.6230 | 0.8044 |
| Tb927.11.2200 | 110.3253 | 229.7003 | 1054.2973 | 160.2675 | 122.1813 | 168.0724 | 1.6302 | 0.8033 |
| Tb927.5.2680 | 330.9759 | 87.3860 | 401.9144 | 125.0439 | 104.1471 | 122.8327 | 1.2225 | 0.8032 |
| Tb927.3.1240 | 16.8293 | 54.9283 | 102.9056 | 130.3274 | 155.5444 | 156.5568 | -1.3414 | 0.8021 |
| Tb927.11.15610 | 5.6098 | 2.4967 | 1.9416 | 9.2462 | 15.3290 | 16.1766 | -1.9988 | 0.7992 |
| Tb927.11.10840 | 235.6100 | 32.4576 | 201.9280 | 387.9002 | 403.9646 | 444.1717 | -1.3915 | 0.7975 |
| Tb927.8.2520 | 194.4717 | 249.6742 | 112.6137 | 383.9376 | 308.3837 | 303.5173 | -0.8419 | 0.7969 |
| Tb927.10.14900 | 22.4390 | 4.9935 | 1.9416 | 22.0148 | 35.1666 | 56.4811 | -1.9340 | 0.7968 |
| Tb927.3.1860 | 2157.8884 | 1245.8743 | 2883.2992 | 1263.2074 | 1169.9644 | 1131.5410 | 0.8190 | 0.7966 |
| Tb927.6.1530 | 76.6667 | 27.4642 | 104.8472 | 171.7152 | 166.8157 | 122.8327 | -1.1340 | 0.7955 |
| Tb927.5.480 | 13.0894 | 4.9935 | 42.7155 | 30.8207 | 72.1365 | 103.6401 | -1.7527 | 0.7952 |
| Tb927.3.3400 | 13.0894 | 49.9348 | 34.9491 | 67.3652 | 81.1536 | 70.1901 | -1.1738 | 0.7949 |
| Tb927.10.4280 | 1.8699 | 9.9870 | 7.7665 | 16.2909 | 18.0341 | 28.5147 | -1.7148 | 0.7943 |
| Tb927.9.11640 | 7.4797 | 49.9348 | 29.1242 | 49.7534 | 100.0894 | 88.0118 | -1.4744 | 0.7941 |
| Tb927.11.10580 | 22.4390 | 39.9479 | 56.3069 | 1.7612 | 14.4273 | 17.2733 | 1.8205 | 0.7936 |
| Tb927.4.3840 | 215.0409 | 189.7524 | 157.2709 | 125.4842 | 114.5167 | 54.0135 | 0.9370 | 0.7928 |
| Tb927.8.6660 | 7.4797 | 34.9544 | 5.8248 | 38.7460 | 72.5874 | 38.3852 | -1.6647 | 0.7919 |
| Tb927.10.15200 | 9.3496 | 2.4967 | 1.9416 | 47.1116 | 9.0171 | 11.5156 | -2.2676 | 0.7915 |

| | | | | | | | | |
|---|---|---|---|---|---|---|---|---|
| Tb927.11.6380 | 13.0894 | 114.8501 | 110.6721 | 187.1255 | 218.6639 | 268.1481 | -1.5019 | 0.7904 |
| Tb927.8.2395 | 7.4797 | 69.9088 | 64.0733 | 133.8498 | 151.4867 | 116.5265 | -1.5127 | 0.7898 |
| Tb927.8.2750 | 1105.1231 | 479.3745 | 7.7665 | 109.1933 | 150.5850 | 63.3356 | 2.3013 | 0.7882 |
| Tb927.9.14480 | 134.6343 | 47.4381 | 7.7665 | 243.4833 | 158.2495 | 225.9243 | -1.7227 | 0.7873 |
| Tb927.9.3370 | 172.0327 | 77.3990 | 67.9565 | 214.4238 | 210.9994 | 196.8613 | -0.9670 | 0.7873 |
| Tb927.8.1010 | 463.7403 | 536.7995 | 130.0882 | 133.8498 | 164.1106 | 200.6998 | 1.1797 | 0.7873 |
| Tb927.6.690 | 33.6586 | 57.4251 | 48.5404 | 72.2084 | 79.3502 | 100.8983 | -0.8643 | 0.7830 |
| Tb927.11.5180 | 69.1871 | 79.8957 | 13.5913 | 132.5289 | 121.2795 | 150.2507 | -1.3182 | 0.7817 |
| Tb927.3.1780 | 84.1464 | 29.9609 | 17.4745 | 0.4403 | 11.2713 | 15.6283 | 2.2637 | 0.7799 |
| Tb927.7.750 | 67.3171 | 4.9935 | 50.4820 | 108.3127 | 123.9847 | 131.8806 | -1.5573 | 0.7787 |
| Tb927.6.3730 | 164.5530 | 47.4381 | 147.5628 | 251.4087 | 218.2130 | 286.7923 | -1.0676 | 0.7752 |
| Tb927.11.10450 | 366.5044 | 307.0993 | 159.2125 | 147.4989 | 171.3243 | 143.1220 | 0.8502 | 0.7732 |
| Tb927.8.3200 | 48.6179 | 117.3469 | 66.0149 | 131.2080 | 128.4932 | 188.9100 | -0.9613 | 0.7724 |
| Tb927.5.3480 | 129.0245 | 37.4511 | 114.5553 | 253.6101 | 133.4526 | 239.9075 | -1.1518 | 0.7707 |
| Tb927.7.5730 | 59.8375 | 42.4446 | 40.7739 | 92.9023 | 92.8758 | 68.8192 | -0.8256 | 0.7705 |
| Tb927.11.8240 | 11.2195 | 32.4576 | 85.4311 | 205.6179 | 116.7710 | 67.1741 | -1.5912 | 0.7703 |
| Tb927.7.2490 | 11.2195 | 47.4381 | 31.0658 | 0.4403 | 14.4273 | 3.2902 | 2.3060 | 0.7627 |
| Tb927.10.90 | 1.8699 | 4.9935 | 5.8248 | 14.0895 | 7.2137 | 30.1598 | -2.0392 | 0.7625 |
| Tb927.6.3200 | 716.1796 | 302.1058 | 149.5044 | 151.9019 | 133.4526 | 210.5703 | 1.2358 | 0.7625 |
| Tb927.10.2000 | 142.1140 | 89.8827 | 159.2125 | 245.6848 | 216.8605 | 190.5551 | -0.7339 | 0.7623 |
| Tb927.10.9380 | 114.0652 | 42.4446 | 3.8832 | 180.9614 | 206.9417 | 173.0076 | -1.8037 | 0.7614 |
| Tb927.6.4560 | 7.4797 | 19.9739 | 81.5479 | 117.9992 | 137.5103 | 84.7216 | -1.6379 | 0.7589 |
| Tb927.8.6130 | 3.7398 | 9.9870 | 77.6646 | 140.0139 | 104.5980 | 102.5433 | -1.9198 | 0.7586 |
| Tb927.9.5320 | 3.7398 | 4.9935 | 3.8832 | 13.6492 | 15.7799 | 11.5156 | -1.7098 | 0.7586 |
| Tb927.10.1030 | 11.2195 | 34.9544 | 34.9491 | 58.5593 | 57.2584 | 58.6745 | -1.1165 | 0.7555 |
| Tb927.10.13970 | 160.8132 | 202.2361 | 149.5044 | 303.8038 | 215.9587 | 282.9538 | -0.6504 | 0.7555 |
| Tb927.4.5160 | 46.7480 | 74.9023 | 143.6796 | 129.8871 | 254.7321 | 184.2490 | -1.0993 | 0.7552 |
| Tb927.10.4450 | 16.8293 | 22.4707 | 36.8907 | 50.6340 | 76.1942 | 39.7561 | -1.1246 | 0.7517 |
| Tb927.7.7530 | 80.4066 | 72.4055 | 102.9056 | 97.3053 | 175.3819 | 197.1354 | -0.8760 | 0.7513 |
| Tb927.3.4430 | 97.2359 | 84.8892 | 1.9416 | 221.0283 | 219.5656 | 241.5526 | -1.8915 | 0.7512 |
| Tb927.7.6850 | 35.5285 | 34.9544 | 1.9416 | 85.4173 | 63.1195 | 79.7864 | -1.6630 | 0.7507 |
| Tb927.10.14200 | 9.3496 | 12.4837 | 83.4895 | 93.3426 | 152.8393 | 94.3179 | -1.6865 | 0.7490 |
| Tb927.9.11510 | 170.1628 | 57.4251 | 79.6062 | 46.6713 | 36.0683 | 2.7418 | 1.8506 | 0.7487 |
| Tb927.7.6540 | 26.1789 | 4.9935 | 27.1826 | 1.3209 | 2.7051 | 9.5963 | 2.0892 | 0.7445 |
| Tb927.6.1430 | 67.3171 | 34.9544 | 77.6646 | 123.7230 | 119.0253 | 91.5761 | -0.8833 | 0.7431 |
| Tb927.10.2530 | 54.2277 | 12.4837 | 64.0733 | 108.3127 | 90.1707 | 106.6560 | -1.2100 | 0.7427 |
| Tb927.10.12260 | 1447.3185 | 1777.6803 | 153.3876 | 346.9527 | 418.3919 | 418.9471 | 1.5120 | 0.7427 |
| Tb927.10.13440 | 7.4797 | 112.3534 | 236.8771 | 356.6392 | 403.5137 | 474.8798 | -1.7920 | 0.7424 |
| Tb927.9.7200 | 228.1303 | 342.0537 | 357.2573 | 510.7426 | 455.3619 | 456.7839 | -0.6188 | 0.7415 |
| Tb927.3.2370 | 20.5691 | 149.8045 | 79.6062 | 28.6192 | 37.4208 | 4.6611 | 1.8220 | 0.7413 |
| Tb927.10.9900 | 789.1065 | 646.6562 | 922.2674 | 1081.8057 | 1146.9709 | 1171.5713 | -0.5272 | 0.7395 |
| Tb927.10.8100 | 20.5691 | 52.4316 | 15.5329 | 17.1715 | 3.6068 | 6.5803 | 1.6866 | 0.7344 |
| Tb927.7.2080 | 29.9187 | 2.4967 | 1.9416 | 41.3878 | 36.0683 | 60.8680 | -1.9879 | 0.7337 |
| Tb927.4.910 | 1.8699 | 44.9414 | 7.7665 | 95.5441 | 71.6857 | 38.6594 | -1.9402 | 0.7337 |
| Tb927.11.3920 | 9.3496 | 89.8827 | 71.8398 | 187.1255 | 129.8458 | 148.3314 | -1.4499 | 0.7337 |
| Tb927.10.9910 | 196.3417 | 94.8762 | 27.1826 | 279.1473 | 249.3219 | 264.5837 | -1.3153 | 0.7337 |
| Tb927.5.3010 | 48.6179 | 39.9479 | 106.7889 | 158.5063 | 100.9911 | 137.3642 | -1.0171 | 0.7323 |
| Tb927.7.1430 | 44.8781 | 37.4511 | 217.4609 | 237.3192 | 284.4885 | 267.8739 | -1.3942 | 0.7310 |
| Tb927.11.10040 | 544.1469 | 431.9364 | 384.4399 | 844.9268 | 582.0517 | 667.3542 | -0.6218 | 0.7310 |
| Tb927.4.1890 | 704.9601 | 257.1644 | 304.8336 | 825.5538 | 769.1558 | 821.9917 | -0.9302 | 0.7304 |
| Tb927.8.2780 | 439.4313 | 369.5178 | 75.7230 | 164.2302 | 112.7133 | 71.2868 | 1.3453 | 0.7304 |
| Tb927.9.13340 | 59.8375 | 12.4837 | 99.0224 | 123.2827 | 150.1342 | 162.5888 | -1.3394 | 0.7299 |
| Tb927.3.4640 | 218.7807 | 49.9348 | 143.6796 | 365.0049 | 281.7833 | 248.6813 | -1.1139 | 0.7248 |
| Tb927.10.9830 | 7.4797 | 17.4772 | 25.2410 | 50.1937 | 29.7563 | 38.6594 | -1.2449 | 0.7245 |
| Tb927.8.8030 | 33.6586 | 7.4902 | 50.4820 | 4.8432 | 11.7222 | 13.1606 | 1.6301 | 0.7236 |
| Tb927.11.14180 | 201.9514 | 57.4251 | 54.3652 | 212.2224 | 222.2707 | 276.3735 | -1.1759 | 0.7197 |
| Tb927.8.4140 | 91.6261 | 19.9739 | 48.5404 | 129.4468 | 119.9270 | 106.1077 | -1.1394 | 0.7197 |
| Tb927.4.2300 | 297.3174 | 159.7915 | 199.9864 | 295.8785 | 389.9881 | 409.3508 | -0.7344 | 0.7194 |
| Tb927.11.19410 | 3.7398 | 29.9609 | 5.8248 | 0.4403 | 5.4102 | 0.8225 | 2.5654 | 0.7173 |
| Tb927.11.1690 | 4373.7443 | 4244.4615 | 4712.3011 | 3613.0638 | 3273.1952 | 2937.2907 | 0.4405 | 0.7166 |
| Tb927.11.12370 | 145.8538 | 69.9088 | 108.7305 | 180.9614 | 178.9888 | 189.7326 | -0.7539 | 0.7165 |
| Tb927.8.2930 | 16.8293 | 17.4772 | 19.4162 | 34.3430 | 28.4038 | 48.2557 | -1.0496 | 0.7160 |
| Tb927.8.7720 | 5.6098 | 27.4642 | 1.9416 | 77.0517 | 37.8717 | 17.8217 | -1.9542 | 0.7154 |
| Tb927.11.8030 | 921.8709 | 334.5634 | 19.4162 | 111.8350 | 96.0318 | 134.0740 | 1.8997 | 0.7148 |
| Tb927.1.2550 | 28.0488 | 9.9870 | 11.6497 | 8.3656 | 4.0577 | 4.9352 | 1.5334 | 0.7111 |
| Tb927.9.15630 | 14.9594 | 17.4772 | 36.8907 | 38.7460 | 52.2990 | 57.0294 | -1.0893 | 0.7089 |
| Tb927.9.12140 | 95.3660 | 67.4120 | 157.2709 | 38.7460 | 44.6345 | 76.2220 | 1.0045 | 0.7083 |
| Tb927.11.15150 | 127.1546 | 299.6090 | 2157.1349 | 363.6840 | 204.2366 | 187.2650 | 1.7750 | 0.7079 |
| Tb927.11.3550 | 110.3253 | 364.5243 | 196.1032 | 524.8321 | 359.7810 | 438.6881 | -0.9833 | 0.7064 |
| Tb927.11.8330 | 114.0652 | 62.4186 | 60.1901 | 197.6926 | 99.6386 | 153.8150 | -0.9268 | 0.7062 |
| Tb927.10.10720 | 190.7319 | 212.2231 | 99.0224 | 66.9249 | 114.0659 | 92.1245 | 0.8761 | 0.7062 |
| Tb927.9.10650 | 1.8699 | 44.9414 | 23.2994 | 65.6040 | 68.5297 | 84.1733 | -1.6558 | 0.7052 |
| Tb927.5.730 | 91.6261 | 67.4120 | 506.7617 | 28.6192 | 96.0318 | 89.9311 | 1.6343 | 0.7042 |
| Tb927.11.11860 | 1.8699 | 14.9805 | 75.7230 | 92.0217 | 108.6557 | 144.4929 | -1.8952 | 0.7020 |
| Tb927.11.9180 | 332.8459 | 117.3469 | 246.5852 | 459.6684 | 401.2595 | 415.6569 | -0.8702 | 0.7020 |

| | | | | | | | | |
|---|---|---|---|---|---|---|---|---|
| Tb927.10.10970 | 13.0894 | 4.9935 | 3.8832 | 22.4551 | 23.8952 | 16.1766 | -1.4852 | 0.7002 |
| Tb927.6.3800 | 1.8699 | 9.9870 | 31.0658 | 44.4698 | 50.0447 | 41.1270 | -1.6552 | 0.6994 |
| Tb927.10.4500 | 387.0736 | 77.3990 | 99.0224 | 43.5892 | 21.6410 | 120.3650 | 1.6018 | 0.6994 |
| Tb927.11.4740 | 71.0570 | 109.8567 | 232.9939 | 325.8186 | 216.4096 | 292.8243 | -1.0116 | 0.6993 |
| Tb927.7.3540 | 54.2277 | 84.8892 | 56.3069 | 108.7530 | 94.2283 | 117.6232 | -0.7240 | 0.6993 |
| Tb927.6.4310 | 26.1789 | 177.2687 | 81.5479 | 8.3656 | 28.8546 | 52.6426 | 1.6582 | 0.6990 |
| Tb927.10.12370 | 261.7889 | 114.8501 | 289.3007 | 442.0565 | 370.1506 | 380.2877 | -0.8371 | 0.6981 |
| Tb927.3.5510 | 172.0327 | 89.8827 | 267.9430 | 377.3331 | 321.4584 | 294.1952 | -0.9025 | 0.6961 |
| Tb927.11.16290 | 33.6586 | 87.3860 | 104.8472 | 109.6335 | 166.3649 | 179.8621 | -1.0164 | 0.6961 |
| Tb927.10.9050 | 80.4066 | 27.4642 | 178.6286 | 241.7222 | 205.1383 | 230.3112 | -1.2361 | 0.6957 |
| Tb927.10.4760 | 72.9269 | 82.3925 | 9.7081 | 174.7973 | 137.5103 | 115.1556 | -1.3773 | 0.6954 |
| Tb927.1.2360 | 91.6261 | 74.9023 | 42.7155 | 41.3878 | 41.9294 | 21.9344 | 0.9946 | 0.6879 |
| Tb927.3.3340 | 57.9675 | 12.4837 | 1.9416 | 61.2011 | 82.9570 | 112.6880 | -1.8191 | 0.6875 |
| Tb927.2.2130 | 330.9759 | 149.8045 | 357.2573 | 605.8464 | 406.6697 | 487.4921 | -0.8373 | 0.6839 |
| Tb927.11.7660 | 166.4229 | 37.4511 | 69.8982 | 201.6553 | 205.1383 | 183.1523 | -1.1012 | 0.6839 |
| Tb927.8.3010 | 1.8699 | 44.9414 | 11.6497 | 146.1781 | 30.2072 | 47.4331 | -1.9557 | 0.6836 |
| Tb927.11.16860 | 269.2686 | 182.2622 | 87.3727 | 331.5424 | 282.2342 | 414.5602 | -0.9321 | 0.6835 |
| Tb927.5.294b | 7.4797 | 2.4967 | 1.9416 | 0.4403 | 0.9017 | 0.5484 | 2.6851 | 0.6831 |
| Tb927.3.4460 | 104.7156 | 77.3990 | 23.2994 | 242.6027 | 140.6662 | 97.6081 | -1.2272 | 0.6797 |
| Tb927.7.4460 | 211.3010 | 169.7785 | 287.3591 | 408.5941 | 347.6079 | 299.4046 | -0.6565 | 0.6797 |
| Tb927.8.860 | 220.6506 | 616.6953 | 1658.1397 | 341.6692 | 412.9817 | 250.0522 | 1.3128 | 0.6797 |
| Tb927.9.12510 | 151.4636 | 297.1123 | 308.7169 | 357.5198 | 418.3919 | 504.7654 | -0.7598 | 0.6760 |
| Tb927.8.4010 | 74.7968 | 87.3860 | 13.5913 | 141.7751 | 128.9441 | 140.3802 | -1.2309 | 0.6743 |
| Tb927.11.11690 | 1166.8305 | 694.0943 | 429.0970 | 397.1464 | 390.4390 | 489.1372 | 0.8431 | 0.6742 |
| Tb927.10.8690 | 18.6992 | 2.4967 | 25.2410 | 33.9027 | 46.4379 | 43.3204 | -1.3879 | 0.6735 |
| Tb927.11.8700 | 44.8781 | 62.4186 | 9.7081 | 64.7234 | 109.5574 | 108.3011 | -1.2812 | 0.6733 |
| Tb927.11.16030 | 82.2765 | 127.3338 | 236.8771 | 214.8641 | 307.0311 | 326.5484 | -0.9257 | 0.6732 |
| Tb927.10.4510 | 510.4883 | 322.0797 | 636.8499 | 736.1739 | 783.1322 | 813.4922 | -0.6652 | 0.6730 |
| Tb927.10.4310 | 151.4636 | 139.8176 | 149.5044 | 82.3352 | 101.4420 | 111.3171 | 0.5786 | 0.6719 |
| Tb927.11.8150 | 104.7156 | 102.3664 | 31.0658 | 109.6335 | 214.6062 | 176.8461 | -1.0759 | 0.6704 |
| Tb927.11.1670 | 188.8620 | 162.2882 | 58.2485 | 279.1473 | 226.7792 | 279.9378 | -0.9420 | 0.6689 |
| Tb927.11.6120 | 5.6098 | 4.9935 | 1.9416 | 0.8806 | 0.9017 | 0.5484 | 2.4439 | 0.6689 |
| Tb927.7.310 | 11.2195 | 12.4837 | 3.8832 | 0.4403 | 1.3526 | 4.1127 | 2.1802 | 0.6677 |
| Tb927.11.14550 | 3.7398 | 57.4251 | 33.0075 | 132.5289 | 59.9635 | 82.2540 | -1.5567 | 0.6652 |
| Tb927.11.14460 | 1.8699 | 77.3990 | 83.4895 | 223.2298 | 137.9611 | 186.9908 | -1.7552 | 0.6623 |
| Tb927.10.16125 | 115.9351 | 22.4707 | 939.7420 | 114.9171 | 84.3096 | 87.7376 | 1.9103 | 0.6607 |
| Tb927.2.380 | 41.1383 | 37.4511 | 1.9416 | 65.1637 | 65.3737 | 113.5105 | -1.6046 | 0.6572 |
| Tb927.5.4330 | 125.2847 | 339.5569 | 126.2050 | 320.5350 | 417.9410 | 385.4971 | -0.9317 | 0.6566 |
| Tb927.11.16230 | 203.8213 | 52.4316 | 116.4969 | 194.1703 | 284.9393 | 274.7284 | -1.0111 | 0.6563 |
| Tb927.11.4350 | 59.8375 | 92.3795 | 155.3292 | 51.9549 | 65.8246 | 47.7073 | 0.8956 | 0.6528 |
| Tb927.11.2470 | 7.4797 | 4.9935 | 1.9416 | 0.8806 | 0.4509 | 1.3709 | 2.3843 | 0.6524 |
| Tb927.10.11970 | 149.5936 | 167.2817 | 58.2485 | 317.8933 | 245.2642 | 166.4273 | -0.9619 | 0.6520 |
| Tb927.9.12990 | 254.3092 | 217.2166 | 38.8323 | 563.1378 | 317.4007 | 332.8546 | -1.2502 | 0.6505 |
| Tb927.7.4925 | 9.3496 | 7.4902 | 1.9416 | 0.8806 | 1.8034 | 1.6451 | 2.1067 | 0.6502 |
| Tb927.9.4630 | 9.3496 | 94.8762 | 145.6212 | 236.8789 | 227.2301 | 223.4567 | -1.4618 | 0.6501 |
| Tb927.7.3770 | 3.7398 | 44.9414 | 1.9416 | 31.2610 | 79.3502 | 82.2540 | -1.9559 | 0.6487 |
| Tb927.3.2150 | 196.3417 | 152.3013 | 242.7020 | 358.4004 | 221.8198 | 392.3516 | -0.7161 | 0.6478 |
| Tb927.2.2590 | 200.0815 | 529.3093 | 17.4745 | 52.3951 | 76.1942 | 100.0757 | 1.7056 | 0.6452 |
| Tb927.8.2080 | 1.8699 | 7.4902 | 3.8832 | 7.9253 | 10.8205 | 27.4180 | -1.8477 | 0.6441 |
| Tb927.11.4920 | 1.8699 | 19.9739 | 67.9565 | 105.6709 | 117.6727 | 74.0286 | -1.7250 | 0.6437 |
| Tb927.6.410 | 72.9269 | 12.4837 | 114.5553 | 164.6705 | 223.6233 | 117.0749 | -1.3307 | 0.6436 |
| Tb927.7.3510 | 71.0570 | 139.8176 | 85.4311 | 170.3943 | 142.9205 | 173.2818 | -0.7239 | 0.6427 |
| Tb927.5.3980 | 301.0572 | 749.0226 | 1316.4154 | 331.9827 | 422.9004 | 415.3828 | 1.0158 | 0.6405 |
| Tb927.6.2810 | 22.4390 | 29.9609 | 64.0733 | 47.5519 | 103.2454 | 98.4306 | -1.0948 | 0.6384 |
| Tb927.11.11450 | 50.4879 | 77.3990 | 36.8907 | 1.7612 | 18.4850 | 31.2565 | 1.6702 | 0.6382 |
| Tb927.10.1540 | 91.6261 | 47.4381 | 145.6212 | 141.7751 | 195.2195 | 196.8613 | -0.9015 | 0.6355 |
| Tb927.8.5010 | 37.3984 | 17.4772 | 29.1242 | 51.9549 | 60.4143 | 44.6913 | -0.8863 | 0.6348 |
| Tb927.5.4150 | 99.1058 | 77.3990 | 13.5913 | 211.7821 | 116.7710 | 131.6064 | -1.2766 | 0.6345 |
| Tb927.8.6500 | 22.4390 | 2.4967 | 118.4386 | 117.5589 | 185.7516 | 196.3129 | -1.7959 | 0.6321 |
| Tb927.11.16915 | 72.9269 | 172.2752 | 133.9715 | 86.7382 | 42.3802 | 71.5610 | 0.9138 | 0.6298 |
| Tb927.4.3340 | 3.7398 | 22.4707 | 13.5913 | 37.8654 | 27.5021 | 30.4340 | -1.2962 | 0.6296 |
| Tb927.10.10070 | 168.2929 | 32.4576 | 71.8398 | 41.3878 | 28.4038 | 49.3524 | 1.1981 | 0.6296 |
| Tb927.11.9900 | 67.3171 | 62.4186 | 100.9640 | 187.1255 | 100.9911 | 115.7040 | -0.8042 | 0.6293 |
| Tb927.11.17000 | 52.3578 | 92.3795 | 198.0448 | 298.5203 | 224.0741 | 175.4752 | -1.0249 | 0.6289 |
| Tb927.11.8170 | 29.9187 | 129.8306 | 1.9416 | 165.1108 | 197.0229 | 206.1834 | -1.8212 | 0.6278 |
| Tb927.7.3060 | 119.6749 | 192.2491 | 27.1826 | 280.0279 | 234.8946 | 253.6165 | -1.1844 | 0.6277 |
| Tb927.10.6450 | 259.9190 | 289.6221 | 145.6212 | 98.6262 | 167.7174 | 140.6544 | 0.7707 | 0.6277 |
| Tb927.11.4700 | 33.6586 | 7.4902 | 108.7305 | 108.3127 | 171.3243 | 136.8158 | -1.4675 | 0.6258 |
| Tb927.5.1520 | 97.2359 | 64.9153 | 27.1826 | 190.2076 | 78.8993 | 133.5257 | -1.0881 | 0.6257 |
| Tb927.9.5860 | 7.4797 | 39.9479 | 33.0075 | 14.0895 | 0.9017 | 0.2742 | 2.4027 | 0.6238 |
| Tb927.11.6460 | 1.8699 | 22.4707 | 66.0149 | 136.0513 | 90.1707 | 66.8999 | -1.6962 | 0.6227 |
| Tb927.11.16310 | 875.1228 | 199.7394 | 139.7963 | 161.1481 | 148.3307 | 195.7645 | 1.2663 | 0.6227 |
| Tb927.10.350 | 31.7887 | 7.4902 | 38.8323 | 0.8806 | 10.3696 | 10.4188 | 1.8527 | 0.6227 |
| Tb927.11.14110 | 89.7562 | 114.8501 | 23.2994 | 121.0812 | 153.2901 | 219.6182 | -1.1211 | 0.6209 |
| Tb927.9.6890 | 114.0652 | 39.9479 | 5.8248 | 26.4177 | 7.2137 | 13.4348 | 1.7667 | 0.6207 |

| | | | | | | | | |
|---|---|---|---|---|---|---|---|---|
| Tb927.9.8820 | 5.6098 | 7.4902 | 1.9416 | 36.1042 | 25.2478 | 2.1934 | -2.0928 | 0.6199 |
| Tb927.11.9760 | 78.5367 | 19.9739 | 58.2485 | 100.3873 | 117.2219 | 94.8663 | -0.9833 | 0.6195 |
| Tb927.10.5150 | 295.4475 | 147.3078 | 180.5703 | 359.2810 | 330.4755 | 310.0976 | -0.6784 | 0.6195 |
| Tb927.8.8250 | 560.9762 | 32.4576 | 56.3069 | 64.7234 | 64.4720 | 71.2868 | 1.6979 | 0.6195 |
| Tb927.9.3470 | 5.6098 | 19.9739 | 64.0733 | 105.6709 | 52.2990 | 91.0278 | -1.4708 | 0.6194 |
| Tb927.11.2970 | 265.5287 | 114.8501 | 64.0733 | 285.3114 | 324.6144 | 283.2280 | -1.0048 | 0.6194 |
| Tb927.11.9040 | 119.6749 | 24.9674 | 7.7665 | 9.2462 | 7.2137 | 26.8696 | 1.8130 | 0.6194 |
| Tb927.10.4290 | 145.8538 | 102.3664 | 104.8472 | 158.5063 | 173.1277 | 203.7158 | -0.5979 | 0.6190 |
| Tb927.10.3770 | 99.1058 | 227.2035 | 135.9131 | 278.7070 | 242.1082 | 247.0362 | -0.7377 | 0.6184 |
| Tb927.7.2600 | 97.2359 | 9.9870 | 77.6646 | 18.4924 | 27.5021 | 24.9504 | 1.3885 | 0.6184 |
| Tb927.6.3980 | 173.9026 | 778.9835 | 555.3021 | 220.5880 | 267.8069 | 261.5678 | 1.0067 | 0.6173 |
| Tb927.7.5200 | 130.8944 | 1438.1234 | 401.9144 | 195.0508 | 283.1359 | 277.7444 | 1.3815 | 0.6169 |
| Tb927.10.790 | 11.2195 | 1235.8873 | 299.0088 | 151.0213 | 134.8051 | 118.4458 | 1.9346 | 0.6169 |
| Tb927.3.4800 | 254.3092 | 724.0552 | 601.9008 | 248.7669 | 369.6997 | 250.6006 | 0.8618 | 0.6167 |
| Tb927.2.3880 | 5.6098 | 72.4055 | 7.7665 | 70.8876 | 119.9270 | 76.7704 | -1.6597 | 0.6160 |
| Tb927.9.12440 | 100.9757 | 104.8632 | 99.0224 | 168.1928 | 171.7751 | 120.0909 | -0.5932 | 0.6129 |
| Tb927.2.4925 | 209.4311 | 89.8827 | 67.9565 | 249.2072 | 250.6745 | 194.6678 | -0.9159 | 0.6126 |
| Tb927.3.1850 | 3.7398 | 44.9414 | 60.1901 | 133.8498 | 98.2860 | 69.9159 | -1.4757 | 0.6125 |
| Tb927.7.5615 | 3.7398 | 19.9739 | 15.5329 | 14.0895 | 44.6345 | 48.8040 | -1.4734 | 0.6123 |
| Tb927.11.16420 | 63.5773 | 94.8762 | 128.1466 | 195.0508 | 157.7987 | 127.7679 | -0.7458 | 0.6111 |
| Tb927.7.1600 | 29.9187 | 1308.2928 | 1032.9395 | 301.6023 | 208.2942 | 216.0539 | 1.7074 | 0.6111 |
| Tb927.7.3400 | 48.6179 | 84.8892 | 25.2410 | 94.6635 | 79.3502 | 139.8318 | -0.9944 | 0.6108 |
| Tb927.10.8150 | 130.8944 | 259.6612 | 60.1901 | 86.2979 | 68.9806 | 64.9807 | 1.0293 | 0.6090 |
| Tb927.11.12960 | 104.7156 | 49.9348 | 79.6062 | 132.0886 | 114.5167 | 141.4769 | -0.7205 | 0.6084 |
| Tb927.11.16070 | 3.7398 | 122.3404 | 87.3727 | 264.6175 | 190.7110 | 188.6359 | -1.5972 | 0.6078 |
| Tb927.11.16520 | 334.7158 | 671.6236 | 528.1194 | 328.4603 | 327.7704 | 330.3869 | 0.6356 | 0.6073 |
| Tb927.3.4400 | 325.3662 | 1483.0648 | 23.2994 | 126.8051 | 188.9075 | 202.6190 | 1.8205 | 0.6055 |
| Tb927.10.8280 | 71.0570 | 64.9153 | 75.7230 | 142.6557 | 91.9741 | 100.8983 | -0.6618 | 0.6053 |
| Tb927.7.1840 | 100.9757 | 97.3729 | 145.6212 | 154.5437 | 176.7345 | 188.9100 | -0.5944 | 0.6046 |
| Tb927.10.240 | 170.1628 | 204.7328 | 357.2573 | 474.6384 | 417.4902 | 322.9841 | -0.7298 | 0.6035 |
| Tb927.10.15390 | 1.8699 | 19.9739 | 19.4162 | 29.4998 | 33.3631 | 45.5139 | -1.4110 | 0.6032 |
| Tb927.8.1630 | 5.6098 | 9.9870 | 11.6497 | 2.6418 | 1.3526 | 4.3869 | 1.6738 | 0.6029 |
| Tb927.3.2380 | 46.7480 | 84.8892 | 3.8832 | 99.5068 | 147.4290 | 131.6064 | -1.4896 | 0.6017 |
| Tb927.11.2060 | 87.8863 | 9.9870 | 25.2410 | 124.6036 | 103.2454 | 82.2540 | -1.3218 | 0.6003 |
| Tb927.6.3860 | 50.4879 | 2.4967 | 60.1901 | 111.8350 | 79.3502 | 127.4937 | -1.4839 | 0.5997 |
| Tb927.8.4110 | 102.8456 | 77.3990 | 17.4745 | 145.7378 | 131.6492 | 147.7830 | -1.1057 | 0.5997 |
| Tb927.8.4330 | 409.5126 | 142.3143 | 120.3802 | 452.6236 | 529.7527 | 343.8218 | -0.9782 | 0.5981 |
| Tb927.7.4645 | 3.7398 | 59.9218 | 13.5913 | 100.8276 | 77.0959 | 47.1590 | -1.5617 | 0.5959 |
| Tb927.10.1740 | 31.7887 | 119.8436 | 118.4386 | 142.2154 | 155.9953 | 251.1489 | -1.0287 | 0.5959 |
| Tb927.10.5770 | 248.6994 | 159.7915 | 312.6001 | 410.3553 | 404.4154 | 317.7747 | -0.6482 | 0.5956 |
| Tb927.7.5620 | 52.3578 | 19.9739 | 40.7739 | 105.2306 | 55.0041 | 61.6905 | -0.9600 | 0.5943 |
| Tb927.6.120 | 192.6018 | 22.4707 | 60.1901 | 26.8580 | 15.7799 | 56.7553 | 1.4707 | 0.5933 |
| Tb927.10.15520 | 5.6098 | 79.8957 | 151.4460 | 173.9167 | 305.2277 | 210.2961 | -1.5414 | 0.5919 |
| Tb927.11.16180 | 216.9108 | 359.5309 | 176.6870 | 506.7800 | 412.0799 | 318.0488 | -0.7185 | 0.5919 |
| Tb927.3.3820 | 84.1464 | 237.1905 | 133.9715 | 44.9101 | 105.9505 | 81.7057 | 0.9653 | 0.5917 |
| Tb927.10.5200 | 52.3578 | 14.9805 | 69.8982 | 107.8724 | 89.7198 | 83.0766 | -1.0203 | 0.5896 |
| Tb927.10.10790 | 56.0976 | 29.9609 | 7.7665 | 3.9627 | 18.0341 | 0.5484 | 2.0665 | 0.5895 |
| Tb927.4.480 | 162.6831 | 773.9900 | 372.7902 | 805.7405 | 857.0722 | 937.9699 | -0.9917 | 0.5885 |
| Tb927.11.12230 | 1.8699 | 39.9479 | 54.3652 | 15.4103 | 0.9017 | 0.2742 | 2.5409 | 0.5884 |
| Tb927.7.5110 | 110.3253 | 152.3013 | 11.6497 | 235.9983 | 227.6809 | 222.6342 | -1.3266 | 0.5877 |
| Tb927.10.11410 | 188.8620 | 259.6612 | 99.0224 | 339.0274 | 388.1847 | 232.5047 | -0.8122 | 0.5874 |
| Tb927.10.13550 | 11.2195 | 7.4902 | 1.9416 | 11.8880 | 20.7393 | 24.4020 | -1.4676 | 0.5865 |
| Tb927.11.7707 | 71.0570 | 17.4772 | 48.5404 | 19.8133 | 4.9594 | 27.1438 | 1.4024 | 0.5865 |
| Tb927.6.1730 | 323.4963 | 17.4772 | 182.5119 | 94.6635 | 55.9058 | 28.7889 | 1.5483 | 0.5863 |
| Tb927.10.14440 | 132.7644 | 4.9935 | 62.1317 | 206.9388 | 176.2837 | 177.3945 | -1.4818 | 0.5858 |
| Tb927.4.4610 | 99.1058 | 72.4055 | 108.7305 | 146.1781 | 135.2560 | 135.1708 | -0.5659 | 0.5858 |
| Tb927.4.2440 | 102.8456 | 74.9023 | 69.8982 | 166.8719 | 205.1383 | 77.8671 | -0.8583 | 0.5853 |
| Tb927.8.5290 | 71.0570 | 24.9674 | 862.0773 | 68.6861 | 82.9570 | 122.0101 | 1.8082 | 0.5849 |
| Tb927.10.8930 | 14.9594 | 19.9739 | 54.3652 | 13.6492 | 13.5256 | 12.8865 | 1.1622 | 0.5845 |
| Tb927.10.4140 | 3.7398 | 277.1384 | 415.5057 | 72.2084 | 67.1771 | 55.6585 | 1.8359 | 0.5832 |
| Tb927.7.820 | 185.1221 | 4.9935 | 116.4969 | 229.3939 | 394.4967 | 285.4214 | -1.5648 | 0.5787 |
| Tb927.5.2360 | 183.2522 | 39.9479 | 139.7963 | 40.0669 | 68.5297 | 66.3516 | 1.0570 | 0.5778 |
| Tb927.10.6230 | 93.4960 | 167.2817 | 231.0523 | 322.2962 | 250.6745 | 248.4071 | -0.7404 | 0.5755 |
| Tb927.7.4580 | 56.0976 | 17.4772 | 60.1901 | 96.8650 | 94.2283 | 67.9966 | -0.9406 | 0.5747 |
| Tb927.3.4380 | 1041.5458 | 202.2361 | 1516.4018 | 333.3036 | 541.0240 | 363.2885 | 1.1578 | 0.5726 |
| Tb927.11.3120 | 26.1789 | 129.8306 | 141.7379 | 258.0131 | 177.6362 | 191.1035 | -1.0766 | 0.5726 |
| Tb927.8.1700 | 9.3496 | 142.3143 | 209.6945 | 279.1473 | 440.0329 | 277.4702 | -1.4646 | 0.5723 |
| Tb927.9.9320 | 3.7398 | 157.2947 | 27.1826 | 194.6106 | 230.3861 | 174.9269 | -1.6799 | 0.5717 |
| Tb927.10.4860 | 3.7398 | 67.4120 | 1.9416 | 86.7382 | 88.3673 | 85.2700 | -1.8511 | 0.5714 |
| Tb927.1.2340 | 76.6667 | 59.9218 | 44.6572 | 28.6192 | 48.2413 | 18.9184 | 0.9251 | 0.5712 |
| Tb927.10.10920 | 5.6098 | 14.9805 | 3.8832 | 22.8954 | 21.6410 | 14.8057 | -1.3180 | 0.5711 |
| Tb927.10.14160 | 99.1058 | 222.2100 | 153.3876 | 232.4760 | 240.7557 | 288.9858 | -0.6883 | 0.5701 |
| Tb927.9.2120 | 555.3664 | 282.1319 | 312.6001 | 267.6996 | 264.2001 | 170.8142 | 0.7127 | 0.5693 |
| Tb927.11.8470 | 168.2929 | 24.9674 | 54.3652 | 204.2970 | 133.4526 | 224.5534 | -1.1776 | 0.5664 |
| Tb927.9.10670 | 192.6018 | 54.9283 | 79.6062 | 156.3049 | 250.6745 | 223.1825 | -0.9410 | 0.5657 |

| | | | | | | | | |
|---|---|---|---|---|---|---|---|---|
| Tb927.9.13520 | 903.1716 | 332.0667 | 110.6721 | 222.3492 | 159.6021 | 208.9252 | 1.1881 | 0.5656 |
| Tb927.10.11870 | 3.7398 | 74.9023 | 100.9640 | 233.3565 | 159.6021 | 117.3491 | -1.5085 | 0.5648 |
| Tb927.10.3760 | 78.5367 | 22.4707 | 186.3951 | 42.7087 | 39.2242 | 42.2237 | 1.2150 | 0.5648 |
| Tb927.5.1330 | 69.1871 | 182.2622 | 110.6721 | 98.1859 | 15.3290 | 39.7561 | 1.2385 | 0.5618 |
| Tb927.2.2140 | 22.4390 | 7.4902 | 124.2634 | 158.9466 | 120.3778 | 148.6056 | -1.4671 | 0.5607 |
| Tb927.7.2040 | 48.6179 | 122.3404 | 165.0373 | 175.6779 | 188.0058 | 249.7780 | -0.8704 | 0.5595 |
| Tb927.10.2060 | 7.4797 | 49.9348 | 34.9491 | 123.7230 | 63.5703 | 38.1110 | -1.2969 | 0.5595 |
| Tb927.3.3890 | 727.3991 | 309.5960 | 232.9939 | 772.2781 | 700.6261 | 791.2836 | -0.8332 | 0.5595 |
| Tb927.7.6830 | 22.4390 | 64.9153 | 1.9416 | 103.0291 | 75.7434 | 76.4962 | -1.5289 | 0.5588 |
| Tb927.8.4620 | 46.7480 | 119.8436 | 21.3578 | 110.5141 | 143.8222 | 138.1867 | -1.0728 | 0.5582 |
| Tb927.7.1660 | 160.8132 | 74.9023 | 149.5044 | 214.4238 | 190.7110 | 209.7477 | -0.6688 | 0.5578 |
| Tb927.10.12730 | 44.8781 | 22.4707 | 85.4311 | 28.1789 | 6.7628 | 27.9664 | 1.2825 | 0.5576 |
| Tb927.10.15970 | 33.6586 | 37.4511 | 1.9416 | 83.2158 | 55.0041 | 55.1102 | -1.4114 | 0.5569 |
| Tb927.3.680 | 102.8456 | 39.9479 | 145.6212 | 216.6253 | 169.0700 | 149.7023 | -0.8862 | 0.5569 |
| Tb927.8.5230 | 29.9187 | 2.4967 | 25.2410 | 69.1264 | 32.9123 | 44.6913 | -1.3275 | 0.5559 |
| Tb927.10.13430 | 884.4724 | 499.3484 | 75.7230 | 213.9835 | 212.3519 | 191.1035 | 1.2413 | 0.5529 |
| Tb927.5.3560 | 138.3741 | 34.9544 | 122.3218 | 281.7890 | 124.8864 | 188.9100 | -1.0050 | 0.5518 |
| Tb927.1.1760 | 99.1058 | 49.9348 | 159.2125 | 10.5671 | 56.8075 | 62.2389 | 1.2509 | 0.5513 |
| Tb927.8.7570 | 13.0894 | 9.9870 | 31.0658 | 69.1264 | 35.6174 | 21.9344 | -1.2137 | 0.5507 |
| Tb927.7.2280 | 235.6100 | 87.3860 | 215.5193 | 410.3553 | 246.6168 | 285.6956 | -0.8040 | 0.5484 |
| Tb927.4.1660 | 56.0976 | 107.3599 | 73.7814 | 39.1863 | 46.4379 | 57.5778 | 0.7189 | 0.5484 |
| Tb927.1.3400 | 7.4797 | 152.3013 | 46.5988 | 151.9019 | 218.6639 | 178.4912 | -1.4191 | 0.5472 |
| Tb927.9.9670 | 102.8456 | 24.9674 | 128.1466 | 147.9392 | 163.2089 | 199.3289 | -0.9896 | 0.5438 |
| Tb927.4.3910 | 1.8699 | 7.4902 | 21.3578 | 40.9475 | 27.9529 | 16.9992 | -1.4772 | 0.5429 |
| Tb927.9.9610 | 41.1383 | 14.9805 | 36.8907 | 77.0517 | 57.2584 | 42.7721 | -0.9128 | 0.5419 |
| Tb927.11.3960 | 1211.7085 | 184.7589 | 1217.3930 | 370.7287 | 466.1823 | 391.8033 | 1.0897 | 0.5412 |
| Tb927.3.5000 | 57.9675 | 187.2557 | 275.7094 | 95.9844 | 48.6922 | 106.9302 | 1.0485 | 0.5409 |
| Tb927.10.14140 | 86.0163 | 167.2817 | 73.7814 | 188.8867 | 166.8157 | 174.3785 | -0.7042 | 0.5408 |
| Tb927.10.6870 | 237.4799 | 87.3860 | 161.1541 | 331.1021 | 200.6297 | 306.2591 | -0.7821 | 0.5408 |
| Tb927.11.14850 | 1275.2858 | 843.8988 | 662.0909 | 1510.6534 | 1224.9685 | 1429.8489 | -0.5824 | 0.5407 |
| Tb927.4.1310 | 11.2195 | 97.3729 | 9.7081 | 95.5441 | 89.7198 | 129.9613 | -1.4287 | 0.5375 |
| Tb927.8.6370 | 78.5367 | 42.4446 | 3.8832 | 59.8802 | 131.1983 | 145.5896 | -1.4304 | 0.5370 |
| Tb927.11.5080 | 7.4797 | 149.8045 | 66.0149 | 142.6557 | 185.7516 | 251.1489 | -1.3821 | 0.5355 |
| Tb927.10.8160 | 172.0327 | 4.9935 | 60.1901 | 219.7074 | 163.6598 | 285.1472 | -1.4903 | 0.5352 |
| Tb927.5.1580 | 18.6992 | 52.4316 | 81.5479 | 86.7382 | 103.6963 | 101.9950 | -0.9395 | 0.5352 |
| Tb927.3.1380 | 753.5780 | 277.1384 | 201.9280 | 778.4422 | 779.9763 | 723.8353 | -0.8877 | 0.5352 |
| Tb927.10.2540 | 43.0082 | 27.4642 | 38.8323 | 60.7608 | 59.0618 | 54.8360 | -0.6650 | 0.5352 |
| Tb927.7.7140 | 448.7809 | 127.3338 | 120.3802 | 516.0262 | 473.8469 | 370.1430 | -0.9633 | 0.5349 |
| Tb927.10.9350 | 138.3741 | 254.6677 | 64.0733 | 343.8707 | 310.1871 | 203.4416 | -0.9113 | 0.5338 |
| Tb927.11.7400 | 424.4720 | 666.6301 | 799.9456 | 524.3918 | 283.5867 | 385.2229 | 0.6641 | 0.5317 |
| Tb927.8.4060 | 100.9757 | 89.8827 | 15.5329 | 147.0587 | 137.9611 | 145.0412 | -1.0615 | 0.5302 |
| Tb927.3.3050 | 1.8699 | 92.3795 | 33.0075 | 134.2901 | 143.8222 | 90.2052 | -1.5424 | 0.5254 |
| Tb927.7.7520 | 84.1464 | 117.3469 | 100.9640 | 105.2306 | 170.4226 | 197.6838 | -0.6501 | 0.5247 |
| Tb927.1.3820 | 1.8699 | 4.9935 | 42.7155 | 63.8428 | 48.6922 | 39.4819 | -1.6068 | 0.5228 |
| Tb927.3.4160 | 3.7398 | 94.8762 | 77.6646 | 146.6184 | 173.1277 | 141.4769 | -1.3922 | 0.5228 |
| Tb927.9.6350 | 48.6179 | 12.4837 | 1.9416 | 50.1937 | 95.5809 | 37.8368 | -1.5335 | 0.5199 |
| Tb927.8.1910 | 44.8781 | 2.4967 | 60.1901 | 97.7456 | 68.5297 | 109.6720 | -1.3492 | 0.5196 |
| Tb927.5.2830 | 11.2195 | 4.9935 | 3.8832 | 14.9700 | 16.2307 | 16.4508 | -1.2269 | 0.5194 |
| Tb927.6.1690 | 84.1464 | 92.3795 | 256.2933 | 199.8941 | 300.7192 | 288.4374 | -0.8644 | 0.5185 |
| Tb927.3.4710 | 177.6425 | 119.8436 | 62.1317 | 286.6323 | 179.4396 | 163.6855 | -0.8074 | 0.5156 |
| Tb927.8.1780 | 14.9594 | 192.2491 | 223.2858 | 263.2966 | 406.2189 | 374.5299 | -1.2795 | 0.5146 |
| Tb927.6.2820 | 188.8620 | 72.4055 | 93.1975 | 62.0816 | 67.1771 | 79.7864 | 0.7657 | 0.5116 |
| Tb927.10.10910 | 7.4797 | 14.9805 | 1.9416 | 25.9774 | 15.3290 | 18.0959 | -1.3194 | 0.5102 |
| Tb927.8.4560 | 82.2765 | 92.3795 | 172.8038 | 213.5433 | 151.9376 | 191.9260 | -0.6799 | 0.5102 |
| Tb927.11.5380 | 5.6098 | 32.4576 | 64.0733 | 86.7382 | 66.2754 | 82.5282 | -1.2064 | 0.5098 |
| Tb927.11.8960 | 13.0894 | 77.3990 | 15.5329 | 97.7456 | 66.7263 | 72.3835 | -1.1774 | 0.5098 |
| Tb927.11.4520 | 104.7156 | 64.9153 | 207.7529 | 175.2376 | 230.3861 | 255.5358 | -0.8053 | 0.5086 |
| Tb927.10.3650 | 284.2279 | 222.2100 | 133.9715 | 454.8251 | 260.5932 | 312.8394 | -0.6830 | 0.5086 |
| Tb927.8.5380 | 136.5042 | 267.1514 | 112.6137 | 107.8724 | 99.6386 | 110.7687 | 0.6927 | 0.5059 |
| Tb927.11.1420 | 16.8293 | 114.8501 | 1.9416 | 121.9618 | 160.5038 | 128.0421 | -1.6291 | 0.5059 |
| Tb927.8.8260 | 630.1632 | 7.4902 | 40.7739 | 61.2011 | 65.3737 | 66.6257 | 1.8132 | 0.5049 |
| Tb927.5.900 | 29.9187 | 7.4902 | 19.4162 | 27.7386 | 47.7905 | 40.0303 | -1.0028 | 0.5041 |
| Tb927.10.9560 | 2760.0028 | 579.2442 | 417.4474 | 717.6814 | 357.5267 | 617.4534 | 1.1504 | 0.5041 |
| Tb927.7.6180 | 117.8050 | 27.4642 | 27.1826 | 133.4095 | 120.3778 | 101.7208 | -1.0363 | 0.5041 |
| Tb927.3.910 | 246.8295 | 114.8501 | 378.6150 | 485.2055 | 379.6185 | 394.8193 | -0.7642 | 0.5017 |
| Tb927.8.2170 | 35.5285 | 4.9935 | 36.8907 | 52.8354 | 54.5533 | 57.3036 | -1.0712 | 0.5011 |
| Tb927.11.440 | 306.6670 | 302.1058 | 322.3082 | 608.0479 | 399.0052 | 344.0959 | -0.5366 | 0.5011 |
| Tb927.7.2220 | 173.9026 | 204.7328 | 40.7739 | 228.0730 | 313.3431 | 259.6485 | -0.9359 | 0.4985 |
| Tb927.8.1990 | 5.6098 | 84.8892 | 21.3578 | 100.8276 | 69.8823 | 105.8335 | -1.3205 | 0.4981 |
| Tb927.8.6700 | 3.7398 | 34.9544 | 15.5329 | 9.2462 | 3.1560 | 6.8545 | 1.4742 | 0.4981 |
| Tb927.4.600 | 78.5367 | 149.8045 | 1.9416 | 291.4755 | 201.5314 | 177.1203 | -1.5445 | 0.4972 |
| Tb927.10.6310 | 39.2683 | 2.4967 | 9.7081 | 33.0222 | 41.4785 | 60.3196 | -1.3702 | 0.4972 |
| Tb927.11.6850 | 3.7398 | 52.4316 | 23.2994 | 47.9922 | 97.3843 | 48.8040 | -1.3044 | 0.4972 |
| Tb927.8.4990 | 26.1789 | 19.9739 | 44.6572 | 55.9175 | 53.6515 | 45.5139 | -0.7604 | 0.4972 |
| Tb927.8.1740 | 293.5775 | 87.3860 | 168.9206 | 110.0738 | 107.7539 | 103.0917 | 0.7807 | 0.4972 |

| | | | | | | | | |
|---|---|---|---|---|---|---|---|---|
| Tb927.11.12660 | 145.8538 | 97.3729 | 11.6497 | 245.6848 | 149.2325 | 189.4584 | -1.1974 | 0.4967 |
| Tb927.5.2790 | 155.2034 | 89.8827 | 188.3367 | 251.4087 | 203.7857 | 206.7317 | -0.6060 | 0.4953 |
| Tb927.10.2480 | 95.3660 | 2.4967 | 23.2994 | 1.3209 | 22.5427 | 8.2254 | 1.9234 | 0.4940 |
| Tb927.8.6170 | 181.3823 | 347.0471 | 240.7603 | 346.0722 | 390.4390 | 384.4004 | -0.5467 | 0.4938 |
| Tb927.11.10780 | 67.3171 | 99.8697 | 1.9416 | 134.2901 | 162.3072 | 164.7822 | -1.4521 | 0.4935 |
| Tb927.5.1070 | 13.0894 | 67.4120 | 15.5329 | 49.7534 | 105.9505 | 56.2069 | -1.1592 | 0.4919 |
| Tb927.6.2120 | 46.7480 | 2.4967 | 79.6062 | 166.8719 | 78.8993 | 92.9470 | -1.3867 | 0.4917 |
| Tb927.8.1260 | 33.6586 | 54.9283 | 11.6497 | 71.7681 | 39.2242 | 92.3987 | -1.0335 | 0.4917 |
| Tb927.10.10980 | 9.3496 | 19.9739 | 3.8832 | 32.1416 | 22.9935 | 17.8217 | -1.1656 | 0.4901 |
| Tb927.2.2230 | 134.6343 | 17.4772 | 275.7094 | 32.5819 | 95.1301 | 41.9495 | 1.3372 | 0.4861 |
| Tb927.2.4870 | 129.0245 | 99.8697 | 1.9416 | 229.8342 | 183.0465 | 234.1497 | -1.4878 | 0.4841 |
| Tb927.6.160 | 233.7401 | 322.0797 | 394.1480 | 444.6983 | 496.8404 | 400.0287 | -0.4982 | 0.4839 |
| Tb927.10.4640 | 102.8456 | 134.8241 | 110.6721 | 279.1473 | 116.7710 | 165.0564 | -0.6893 | 0.4839 |
| Tb927.11.2540 | 13.0894 | 64.9153 | 137.8547 | 135.6110 | 163.6598 | 171.6367 | -1.1255 | 0.4835 |
| Tb927.5.1000 | 201.9514 | 47.4381 | 141.7379 | 74.8502 | 55.9058 | 82.5282 | 0.8788 | 0.4814 |
| Tb927.10.7540 | 56.0976 | 19.9739 | 23.2994 | 51.0743 | 54.5533 | 75.6737 | -0.8569 | 0.4788 |
| Tb927.10.3800 | 106.5855 | 302.1058 | 161.1541 | 122.8424 | 101.4420 | 120.6392 | 0.7198 | 0.4788 |
| Tb927.1.1560 | 602.1144 | 182.2622 | 726.1642 | 265.9384 | 313.7939 | 278.5669 | 0.8168 | 0.4787 |
| Tb927.11.15790 | 1.8699 | 17.4772 | 9.7081 | 36.1042 | 13.0747 | 22.7569 | -1.3385 | 0.4782 |
| Tb927.9.11970 | 138.3741 | 77.3990 | 151.4460 | 147.4989 | 248.4202 | 180.4105 | -0.6453 | 0.4782 |
| Tb927.11.7700 | 11.2195 | 144.8110 | 56.3069 | 132.9692 | 156.8970 | 188.9100 | -1.1807 | 0.4768 |
| Tb927.11.1820 | 44.8781 | 74.9023 | 100.9640 | 119.3200 | 146.5273 | 90.7536 | -0.6922 | 0.4768 |
| Tb927.9.9870 | 138.3741 | 37.4511 | 118.4386 | 117.1186 | 222.2707 | 197.6838 | -0.8624 | 0.4761 |
| Tb927.8.6120 | 517.9680 | 374.5113 | 229.1106 | 170.8346 | 280.8816 | 260.1969 | 0.6558 | 0.4752 |
| Tb927.4.2330 | 99.1058 | 57.4251 | 25.2410 | 18.0521 | 47.7905 | 23.8537 | 1.0219 | 0.4749 |
| Tb927.7.2985 | 3.7398 | 27.4642 | 19.4162 | 55.9175 | 30.6580 | 25.7729 | -1.1676 | 0.4716 |
| Tb927.8.480 | 196.3417 | 167.2817 | 7.7665 | 371.6093 | 307.4820 | 244.0202 | -1.3143 | 0.4705 |
| Tb927.6.3740 | 3.7398 | 9.9870 | 42.7155 | 47.9922 | 46.4379 | 41.4012 | -1.2597 | 0.4705 |
| Tb927.10.10670 | 7.4797 | 2.4967 | 11.6497 | 21.1342 | 18.9358 | 11.2414 | -1.2124 | 0.4705 |
| Tb927.10.1150 | 351.5451 | 104.8632 | 664.0325 | 236.8789 | 174.0294 | 165.6047 | 0.9601 | 0.4705 |
| Tb927.11.11950 | 1.8699 | 12.4837 | 56.3069 | 73.5293 | 74.3908 | 44.1430 | -1.4378 | 0.4699 |
| Tb927.11.12060 | 224.3905 | 302.1058 | 198.0448 | 196.3717 | 126.6898 | 177.1203 | 0.5319 | 0.4699 |
| Tb927.5.4320 | 115.9351 | 22.4707 | 194.1616 | 251.4087 | 197.4738 | 232.2305 | -1.0300 | 0.4696 |
| Tb927.11.13350 | 31.7887 | 79.8957 | 153.3876 | 175.2376 | 163.6598 | 148.0572 | -0.8772 | 0.4686 |
| Tb927.1.2120 | 54.2277 | 184.7589 | 159.2125 | 214.4238 | 224.9758 | 232.5047 | -0.7586 | 0.4683 |
| Tb927.5.950 | 22.4390 | 22.4707 | 31.0658 | 31.7013 | 46.8887 | 47.1590 | -0.7244 | 0.4677 |
| Tb927.4.4690 | 157.0733 | 77.3990 | 126.2050 | 273.4234 | 124.8864 | 191.3777 | -0.7052 | 0.4664 |
| Tb927.10.14370 | 216.9108 | 99.8697 | 120.3802 | 278.2667 | 203.7857 | 200.1514 | -0.6379 | 0.4662 |
| Tb927.10.3680 | 24.3090 | 7.4902 | 5.8248 | 27.7386 | 47.7905 | 14.2574 | -1.2370 | 0.4658 |
| Tb927.3.1720 | 224.3905 | 44.9414 | 184.4535 | 93.3426 | 19.8375 | 92.1245 | 1.1458 | 0.4657 |
| Tb927.11.4360 | 39.2683 | 14.9805 | 97.0808 | 79.2532 | 97.3843 | 128.8646 | -1.0061 | 0.4641 |
| Tb927.10.15550 | 772.2772 | 337.0602 | 411.6225 | 839.2030 | 669.9681 | 824.1852 | -0.6162 | 0.4636 |
| Tb927.10.7390 | 1.8699 | 37.4511 | 1.9416 | 53.7160 | 30.2072 | 38.9336 | -1.6051 | 0.4617 |
| Tb927.9.8040 | 74.7968 | 302.1058 | 205.8113 | 289.2741 | 389.0864 | 332.8546 | -0.7984 | 0.4617 |
| Tb927.9.13130 | 67.3171 | 67.4120 | 25.2410 | 89.3800 | 121.2795 | 65.8032 | -0.7922 | 0.4617 |
| Tb927.8.5540 | 41.1383 | 52.4316 | 71.8398 | 105.2306 | 59.5126 | 99.2532 | -0.6749 | 0.4617 |
| Tb927.7.6550 | 1.8699 | 4.9935 | 5.8248 | 0.4403 | 2.2543 | 0.2742 | 2.1243 | 0.4617 |
| Tb927.10.12840 | 3.7398 | 2.4967 | 89.3143 | 0.4403 | 8.5662 | 12.8865 | 2.1250 | 0.4617 |
| Tb927.8.1240 | 1.8699 | 24.9674 | 89.3143 | 92.4620 | 116.7710 | 101.9950 | -1.4202 | 0.4587 |
| Tb927.9.2450 | 5.6098 | 47.4381 | 52.4236 | 3.9627 | 13.5256 | 22.2086 | 1.4008 | 0.4587 |
| Tb927.6.5140 | 317.8865 | 858.8793 | 168.9206 | 286.6323 | 219.5656 | 213.5862 | 0.9012 | 0.4586 |
| Tb927.11.3450 | 18.6992 | 202.2361 | 242.7020 | 346.9527 | 309.2854 | 359.4500 | -1.1327 | 0.4585 |
| Tb927.9.8250 | 276.7482 | 134.8241 | 199.9864 | 389.2211 | 270.0611 | 265.6805 | -0.5935 | 0.4585 |
| Tb927.3.3480 | 13.0894 | 174.7719 | 5.8248 | 144.4169 | 249.7727 | 160.3953 | -1.5250 | 0.4578 |
| Tb927.11.10150 | 454.3907 | 524.3158 | 363.0821 | 677.6146 | 493.6844 | 661.5964 | -0.4512 | 0.4578 |
| Tb927.11.14240 | 263.6588 | 94.8762 | 421.3306 | 172.1555 | 61.7669 | 168.3465 | 0.9563 | 0.4578 |
| Tb927.1.4050 | 274.8783 | 309.5960 | 347.5492 | 438.5342 | 376.0117 | 397.8352 | -0.3795 | 0.4574 |
| Tb927.4.5200 | 22.4390 | 7.4902 | 73.7814 | 91.5814 | 43.7328 | 100.8983 | -1.1792 | 0.4568 |
| Tb927.11.9090 | 366.5044 | 44.9414 | 114.5553 | 54.1563 | 89.2690 | 104.4626 | 1.0875 | 0.4561 |
| Tb927.10.13640 | 14.9594 | 4.9935 | 1.9416 | 22.0148 | 24.3461 | 10.1447 | -1.3472 | 0.4559 |
| Tb927.4.1870 | 157.0733 | 127.3338 | 135.9131 | 194.6106 | 165.9140 | 205.9092 | -0.4287 | 0.4553 |
| Tb927.8.2920 | 11.2195 | 17.4772 | 25.2410 | 29.4998 | 24.3461 | 44.9655 | -0.8776 | 0.4551 |
| Tb927.9.1120 | 140.2440 | 204.7328 | 73.7814 | 198.1329 | 227.2301 | 233.6014 | -0.6587 | 0.4551 |
| Tb927.10.3180 | 291.7076 | 59.9218 | 1.9416 | 2.2015 | 27.0512 | 61.6905 | 1.9582 | 0.4551 |
| Tb927.4.3860 | 14.9594 | 42.4446 | 3.8832 | 2.2015 | 13.5256 | 5.2094 | 1.5394 | 0.4546 |
| Tb927.11.13785 | 11.2195 | 109.8567 | 66.0149 | 112.7156 | 111.8116 | 166.4273 | -1.0708 | 0.4544 |
| Tb927.7.1030 | 1.8699 | 24.9674 | 1.9416 | 16.2909 | 26.6003 | 38.1110 | -1.5370 | 0.4539 |
| Tb927.4.3760 | 183.2522 | 309.5960 | 60.1901 | 375.1317 | 311.9905 | 310.6460 | -0.8543 | 0.4537 |
| Tb927.5.2670 | 43.0082 | 29.9609 | 46.5988 | 100.8276 | 83.4079 | 32.0791 | -0.8482 | 0.4536 |
| Tb927.9.11660 | 1.8699 | 2.4967 | 87.3727 | 149.2601 | 89.2690 | 67.7225 | -1.7338 | 0.4533 |
| Tb927.9.2670 | 153.3335 | 137.3208 | 500.9368 | 113.1559 | 130.2966 | 189.7326 | 0.8705 | 0.4520 |
| Tb927.7.4660 | 14.9594 | 84.8892 | 130.0882 | 191.5285 | 122.1813 | 155.4601 | -1.0304 | 0.4516 |
| Tb927.10.2220 | 832.1147 | 197.2426 | 102.9056 | 206.4985 | 122.1813 | 204.5383 | 1.0871 | 0.4516 |
| Tb927.8.4880 | 3.7398 | 2.4967 | 1.9416 | 0.4403 | 0.9017 | 0.5484 | 2.1299 | 0.4490 |
| Tb927.11.4070 | 9.3496 | 57.4251 | 97.0808 | 177.8793 | 96.0318 | 81.9798 | -1.1200 | 0.4477 |

| | | | | | | | | |
|---|---|---|---|---|---|---|---|---|
| Tb927.11.3240 | 16.8293 | 32.4576 | 116.4969 | 143.0960 | 70.3331 | 136.5417 | -1.0753 | 0.4477 |
| Tb927.8.4740 | 1.8699 | 2.4967 | 1.9416 | 3.9627 | 8.1154 | 7.9512 | -1.6836 | 0.4472 |
| Tb927.9.2550 | 28.0488 | 222.2100 | 91.2559 | 200.3344 | 239.8540 | 234.4239 | -0.9877 | 0.4463 |
| Tb927.11.6680 | 87.8863 | 4.9935 | 7.7665 | 85.8576 | 55.9058 | 131.0581 | -1.4303 | 0.4451 |
| Tb927.5.850 | 7.4797 | 52.4316 | 128.1466 | 73.9696 | 183.0465 | 188.0875 | -1.2429 | 0.4443 |
| Tb927.4.1740 | 61.7074 | 94.8762 | 56.3069 | 133.8498 | 82.9570 | 104.1884 | -0.5999 | 0.4443 |
| Tb927.1.1230 | 1.8699 | 74.9023 | 46.5988 | 126.3648 | 73.4891 | 108.3011 | -1.3282 | 0.4441 |
| Tb927.10.4620 | 65.4472 | 39.9479 | 1.9416 | 105.6709 | 86.5638 | 70.1901 | -1.2896 | 0.4441 |
| Tb927.7.280 | 9.3496 | 24.9674 | 11.6497 | 41.3878 | 33.3631 | 16.1766 | -1.0038 | 0.4441 |
| Tb927.8.1670 | 145.8538 | 84.8892 | 60.1901 | 150.1407 | 146.0765 | 152.7183 | -0.6231 | 0.4441 |
| Tb927.9.15980 | 7.4797 | 27.4642 | 7.7665 | 31.7013 | 36.0683 | 19.1926 | -1.0563 | 0.4440 |
| Tb927.3.1370 | 13.0894 | 7.4902 | 7.7665 | 0.4403 | 1.8034 | 6.5803 | 1.6610 | 0.4440 |
| Tb927.11.6590 | 76.6667 | 32.4576 | 19.4162 | 73.5293 | 70.3331 | 87.7376 | -0.8437 | 0.4439 |
| Tb927.3.1740 | 233.7401 | 963.7424 | 926.1506 | 460.9892 | 376.0117 | 379.7393 | 0.8030 | 0.4439 |
| Tb927.7.3920 | 149.5936 | 129.8306 | 493.1704 | 478.1608 | 463.0264 | 427.1725 | -0.8232 | 0.4434 |
| Tb927.11.7920 | 39.2683 | 22.4707 | 38.8323 | 5.2835 | 32.0106 | 5.2094 | 1.2522 | 0.4428 |
| Tb927.11.7290 | 37.3984 | 172.2752 | 93.1975 | 171.2749 | 202.8840 | 158.4761 | -0.8208 | 0.4412 |
| Tb927.11.14520 | 125.2847 | 47.4381 | 291.2423 | 294.5576 | 260.5932 | 312.5652 | -0.9002 | 0.4407 |
| Tb927.8.610 | 338.4556 | 272.1449 | 217.4609 | 342.1095 | 473.8469 | 339.1607 | -0.4796 | 0.4397 |
| Tb927.8.4530 | 35.5285 | 77.3990 | 27.1826 | 79.6935 | 58.6109 | 99.2532 | -0.7760 | 0.4393 |
| Tb927.11.7475 | 278.6182 | 82.3925 | 21.3578 | 346.0722 | 261.0441 | 231.1338 | -1.1306 | 0.4389 |
| Tb927.8.1380 | 3.7398 | 2.4967 | 1.9416 | 3.5224 | 10.3696 | 10.6930 | -1.5830 | 0.4378 |
| Tb927.7.6210 | 196.3417 | 227.2035 | 116.4969 | 315.6918 | 252.0270 | 222.0858 | -0.5506 | 0.4378 |
| Tb927.5.3240 | 168.2929 | 322.0797 | 163.0957 | 111.3947 | 147.8799 | 169.4433 | 0.6038 | 0.4374 |
| Tb927.10.4960 | 57.9675 | 202.2361 | 33.0075 | 59.4399 | 55.0041 | 26.5955 | 1.0514 | 0.4369 |
| Tb927.3.4250 | 602.1144 | 1235.8873 | 2116.3610 | 825.5538 | 850.7602 | 754.5435 | 0.7020 | 0.4366 |
| Tb927.9.1400 | 20.5691 | 109.8567 | 120.3802 | 48.4325 | 49.1430 | 30.1598 | 0.9718 | 0.4363 |
| Tb927.8.3460 | 3.7398 | 42.4446 | 11.6497 | 41.3878 | 30.6580 | 58.4003 | -1.2000 | 0.4362 |
| Tb927.10.5970 | 24.3090 | 44.9414 | 192.2199 | 173.0361 | 181.6939 | 183.7006 | -1.0398 | 0.4357 |
| Tb927.10.4770 | 213.1709 | 716.5650 | 368.9070 | 265.0578 | 207.3925 | 311.4685 | 0.7262 | 0.4357 |
| Tb927.7.3750 | 9.3496 | 19.9739 | 5.8248 | 8.8059 | 1.3526 | 0.5484 | 1.7170 | 0.4348 |
| Tb927.4.4540 | 39.2683 | 54.9283 | 1.9416 | 66.0443 | 73.0382 | 85.8184 | -1.2340 | 0.4344 |
| Tb927.3.4230 | 13.0894 | 94.8762 | 13.5913 | 119.7603 | 89.2690 | 60.8680 | -1.1647 | 0.4344 |
| Tb927.11.10810 | 114.0652 | 369.5178 | 299.0088 | 179.2002 | 180.7922 | 105.2851 | 0.7489 | 0.4344 |
| Tb927.11.9420 | 39.2683 | 389.4918 | 201.9280 | 77.4920 | 133.4526 | 94.0438 | 1.0459 | 0.4344 |
| Tb927.8.1530 | 72.9269 | 44.9414 | 145.6212 | 6.1641 | 60.4143 | 49.3524 | 1.1858 | 0.4344 |
| Tb927.7.6030 | 3.7398 | 27.4642 | 60.1901 | 9.2462 | 13.5256 | 14.8057 | 1.2805 | 0.4344 |
| Tb927.10.10580 | 3.7398 | 7.4902 | 5.8248 | 1.7612 | 0.4509 | 3.0160 | 1.6644 | 0.4344 |
| Tb927.11.15980 | 252.4393 | 352.0406 | 454.3381 | 554.3319 | 451.7550 | 469.1220 | -0.4786 | 0.4326 |
| Tb927.10.3360 | 28.0488 | 42.4446 | 25.2410 | 93.3426 | 44.1836 | 33.1758 | -0.8404 | 0.4323 |
| Tb927.10.2940 | 147.7237 | 39.9479 | 69.8982 | 159.3869 | 129.8458 | 148.0572 | -0.7568 | 0.4314 |
| Tb927.10.7770 | 26.1789 | 24.9674 | 137.8547 | 109.1933 | 138.4120 | 134.3482 | -1.0106 | 0.4314 |
| Tb927.8.6140 | 130.8944 | 721.5585 | 19.4162 | 150.5810 | 80.7027 | 102.2692 | 1.3847 | 0.4308 |
| Tb927.7.2700 | 13.0894 | 94.8762 | 62.1317 | 95.5441 | 94.6792 | 138.1867 | -0.9577 | 0.4305 |
| Tb927.7.5130 | 115.9351 | 107.3599 | 165.0373 | 110.9544 | 85.2113 | 74.3028 | 0.5254 | 0.4296 |
| Tb927.10.13790 | 16.8293 | 9.9870 | 1.9416 | 2.6418 | 0.4509 | 5.4836 | 1.7270 | 0.4296 |
| Tb927.10.9090 | 138.3741 | 39.9479 | 9.7081 | 182.2823 | 89.2690 | 152.7183 | -1.1708 | 0.4285 |
| Tb927.10.1630 | 26.1789 | 44.9414 | 15.5329 | 40.0669 | 84.7604 | 34.8209 | -0.8926 | 0.4285 |
| Tb927.10.6570 | 256.1791 | 114.8501 | 141.7379 | 123.7230 | 95.1301 | 119.8167 | 0.6016 | 0.4285 |
| Tb927.11.7140 | 22.4390 | 14.9805 | 17.4745 | 23.7759 | 27.9529 | 43.5946 | -0.7915 | 0.4283 |
| Tb927.3.620 | 278.6182 | 389.4918 | 584.4263 | 239.5207 | 344.4519 | 269.2448 | 0.5541 | 0.4249 |
| Tb927.7.2770 | 207.5612 | 119.8436 | 145.6212 | 160.2675 | 293.5055 | 251.4231 | -0.5733 | 0.4242 |
| Tb927.7.6730 | 78.5367 | 129.8306 | 139.7963 | 191.5285 | 158.2495 | 147.7830 | -0.5174 | 0.4210 |
| Tb927.1.2970 | 703.0901 | 124.8371 | 3.8832 | 94.2232 | 85.6621 | 97.6081 | 1.5843 | 0.4207 |
| Tb927.5.4120 | 117.8050 | 4.9935 | 48.5404 | 35.2236 | 1.3526 | 18.6442 | 1.6371 | 0.4205 |
| Tb927.11.710 | 682.5210 | 1285.8222 | 188.3367 | 289.7144 | 433.2701 | 429.6401 | 0.9031 | 0.4201 |
| Tb927.11.14810 | 445.0411 | 329.5700 | 324.2498 | 426.2059 | 509.0134 | 512.1683 | -0.3964 | 0.4197 |
| Tb927.11.6760 | 574.0656 | 329.5700 | 106.7889 | 764.7931 | 519.8339 | 519.8453 | -0.8363 | 0.4195 |
| Tb927.2.1890 | 158.9433 | 137.3208 | 34.9491 | 181.4017 | 163.2089 | 236.6174 | -0.8130 | 0.4195 |
| Tb927.8.7530 | 115.9351 | 44.9414 | 128.1466 | 157.1854 | 151.0359 | 146.9605 | -0.6481 | 0.4195 |
| Tb927.2.3000 | 271.1385 | 187.2557 | 174.7454 | 350.0348 | 239.8540 | 293.6468 | -0.4792 | 0.4186 |
| Tb927.6.4370 | 57.9675 | 14.9805 | 1.9416 | 32.1416 | 66.7263 | 92.3987 | -1.3469 | 0.4166 |
| Tb927.9.11870 | 22.4390 | 49.9348 | 46.5988 | 78.3726 | 46.4379 | 66.3516 | -0.6926 | 0.4148 |
| Tb927.8.2120 | 24.3090 | 152.3013 | 157.2709 | 26.4177 | 17.5833 | 101.1724 | 1.1973 | 0.4146 |
| Tb927.7.1560 | 11.2195 | 62.4186 | 3.8832 | 18.0521 | 2.2543 | 5.4836 | 1.5779 | 0.4146 |
| Tb927.11.13750 | 302.9271 | 242.1840 | 83.4895 | 353.1169 | 330.4755 | 338.3382 | -0.7016 | 0.4145 |
| Tb927.5.309b | 87.8863 | 54.9283 | 151.4460 | 171.7152 | 127.5915 | 161.7662 | -0.6428 | 0.4125 |
| Tb927.10.8960 | 9.3496 | 29.9609 | 97.0808 | 3.9627 | 36.0683 | 11.7897 | 1.3994 | 0.4125 |
| Tb927.7.3270 | 31.7887 | 17.4772 | 56.3069 | 59.4399 | 46.8887 | 73.7544 | -0.7602 | 0.4124 |
| Tb927.7.1880 | 127.1546 | 92.3795 | 153.3876 | 163.3496 | 166.8157 | 182.8781 | -0.4556 | 0.4124 |
| Tb927.7.3180 | 1537.0747 | 721.5585 | 908.6761 | 682.8981 | 763.7455 | 763.5914 | 0.5197 | 0.4121 |
| Tb927.11.13070 | 11.2195 | 79.8957 | 3.8832 | 80.1338 | 60.8652 | 88.5602 | -1.2889 | 0.4115 |
| Tb927.8.6570 | 74.7968 | 222.2100 | 3296.8633 | 437.2133 | 467.9858 | 409.0766 | 1.4514 | 0.4110 |
| Tb927.7.300 | 3.7398 | 167.2817 | 240.7603 | 511.1829 | 337.6891 | 212.7637 | -1.3670 | 0.4109 |
| Tb927.2.5270 | 35.5285 | 57.4251 | 1.9416 | 13.6492 | 16.6816 | 6.3061 | 1.3696 | 0.4106 |

| | | | | | | | | |
|---|---|---|---|---|---|---|---|---|
| Tb927.8.7070 | 37.3984 | 309.5960 | 83.4895 | 319.6544 | 247.0676 | 282.6796 | -0.9852 | 0.4105 |
| Tb927.11.14690 | 248.6994 | 242.1840 | 85.4311 | 293.2367 | 316.4990 | 292.8243 | -0.6485 | 0.4100 |
| Tb927.10.9790 | 1.8699 | 17.4772 | 52.4236 | 58.9996 | 45.9870 | 64.7065 | -1.2398 | 0.4100 |
| Tb927.3.5590 | 248.6994 | 32.4576 | 320.3666 | 479.0414 | 319.6550 | 391.8033 | -0.9825 | 0.4100 |
| Tb927.10.10800 | 119.6749 | 269.6481 | 188.3367 | 317.0127 | 281.3325 | 244.5686 | -0.5489 | 0.4100 |
| Tb927.10.4940 | 147.7237 | 289.6221 | 203.8696 | 152.7825 | 146.9782 | 154.0892 | 0.4946 | 0.4089 |
| Tb927.4.2620 | 87.8863 | 59.9218 | 100.9640 | 143.5363 | 169.5209 | 75.9479 | -0.6395 | 0.4084 |
| Tb927.9.10470 | 13.0894 | 14.9805 | 23.2994 | 13.2089 | 3.6068 | 0.2742 | 1.5992 | 0.4060 |
| Tb927.10.3290 | 78.5367 | 117.3469 | 178.6286 | 324.0574 | 134.3543 | 156.2826 | -0.7144 | 0.4050 |
| Tb927.8.4760 | 50.4879 | 227.2035 | 67.9565 | 186.2449 | 218.2130 | 206.4576 | -0.8284 | 0.4049 |
| Tb927.7.3610 | 29.9187 | 109.8567 | 112.6137 | 140.8945 | 131.1983 | 149.1539 | -0.7434 | 0.4049 |
| Tb927.10.2360 | 76.6667 | 147.3078 | 19.4162 | 116.2380 | 145.1748 | 200.9740 | -0.9321 | 0.4047 |
| Tb927.6.4470 | 102.8456 | 79.8957 | 155.3292 | 149.2601 | 193.8669 | 146.6863 | -0.5302 | 0.4043 |
| Tb927.5.2500 | 538.5371 | 1360.7244 | 598.0176 | 438.9745 | 582.9534 | 598.8092 | 0.6225 | 0.4029 |
| Tb927.3.890 | 14.9594 | 122.3404 | 110.6721 | 177.8793 | 144.7239 | 152.1699 | -0.9411 | 0.4012 |
| Tb927.10.1340 | 329.1060 | 434.4331 | 549.4772 | 538.4812 | 603.2418 | 612.7924 | -0.4184 | 0.4012 |
| Tb927.8.1430 | 57.9675 | 2.4967 | 7.7665 | 57.6787 | 52.7498 | 57.5778 | -1.2862 | 0.4002 |
| Tb927.11.10850 | 244.9596 | 586.7344 | 753.3469 | 282.2293 | 436.8769 | 278.0186 | 0.6685 | 0.4002 |
| Tb927.9.3840 | 63.5773 | 74.9023 | 3.8832 | 95.1038 | 91.0724 | 122.0101 | -1.1189 | 0.4001 |
| Tb927.1.4700 | 5.6098 | 24.9674 | 34.9491 | 54.1563 | 25.6986 | 49.0782 | -0.9825 | 0.3994 |
| Tb927.9.15050 | 35.5285 | 92.3795 | 97.0808 | 122.8424 | 90.6215 | 144.7671 | -0.6760 | 0.3990 |
| Tb927.10.5620 | 7.4797 | 14.9805 | 40.7739 | 61.2011 | 36.9700 | 28.2405 | -0.9936 | 0.3983 |
| Tb927.10.15020 | 31.7887 | 164.7850 | 264.0597 | 46.6713 | 89.2690 | 97.6081 | 0.9788 | 0.3983 |
| Tb927.1.5000 | 46.7480 | 154.7980 | 66.0149 | 134.7304 | 138.4120 | 159.0244 | -0.7009 | 0.3974 |
| Tb927.11.10540 | 123.4148 | 59.9218 | 85.4311 | 104.3500 | 120.3778 | 184.2490 | -0.6013 | 0.3932 |
| Tb927.4.780 | 125.2847 | 69.9088 | 33.0075 | 124.1633 | 118.5744 | 131.6064 | -0.7122 | 0.3931 |
| Tb927.10.4010 | 41.1383 | 19.9739 | 31.0658 | 28.6192 | 92.8758 | 44.6913 | -0.8411 | 0.3930 |
| Tb927.7.2020 | 46.7480 | 64.9153 | 15.5329 | 61.6414 | 82.5062 | 71.0126 | -0.7679 | 0.3930 |
| Tb927.4.5335 | 1.8699 | 29.9609 | 89.3143 | 48.8728 | 96.9335 | 160.1211 | -1.3360 | 0.3927 |
| Tb927.3.5080 | 9.3496 | 139.8176 | 44.6572 | 45.7907 | 23.8952 | 3.8385 | 1.3961 | 0.3923 |
| Tb927.2.5120 | 9.3496 | 14.9805 | 3.8832 | 6.6044 | 27.0512 | 29.3373 | -1.1808 | 0.3922 |
| Tb927.9.2240 | 9.3496 | 29.9609 | 46.5988 | 38.7460 | 62.2178 | 54.2876 | -0.8568 | 0.3900 |
| Tb927.9.11260 | 5.6098 | 47.4381 | 69.8982 | 55.4772 | 97.8352 | 99.8015 | -1.0449 | 0.3897 |
| Tb927.3.1820 | 334.7158 | 227.2035 | 225.2274 | 310.4082 | 366.5438 | 372.0623 | -0.4127 | 0.3897 |
| Tb927.11.320 | 1.8699 | 39.9479 | 27.1826 | 10.5671 | 91.0724 | 76.4962 | -1.3780 | 0.3888 |
| Tb927.11.1980 | 149.5936 | 439.4266 | 332.0163 | 460.5490 | 449.0499 | 482.2827 | -0.5980 | 0.3886 |
| Tb927.7.5360 | 24.3090 | 64.9153 | 5.8248 | 38.7460 | 68.9806 | 89.6569 | -1.0691 | 0.3882 |
| Tb927.1.610 | 104.7156 | 87.3860 | 7.7665 | 120.6409 | 120.8287 | 166.7015 | -1.0320 | 0.3872 |
| Tb927.8.2460 | 147.7237 | 39.9479 | 34.9491 | 143.9766 | 134.3543 | 117.6232 | -0.8251 | 0.3872 |
| Tb927.10.2860 | 282.3580 | 107.3599 | 64.0733 | 77.4920 | 88.3673 | 98.1565 | 0.7832 | 0.3872 |
| Tb927.6.4680 | 602.1144 | 282.1319 | 654.3245 | 869.5833 | 694.3141 | 679.9665 | -0.5428 | 0.3870 |
| Tb927.11.16760 | 383.3337 | 611.7018 | 1097.0128 | 452.1833 | 445.4431 | 490.2339 | 0.5921 | 0.3868 |
| Tb927.11.9390 | 48.6179 | 9.9870 | 5.8248 | 32.1416 | 43.7328 | 62.5130 | -1.0917 | 0.3843 |
| Tb927.8.5270 | 7.4797 | 237.1905 | 46.5988 | 292.7964 | 199.7280 | 190.8293 | -1.2353 | 0.3836 |
| Tb927.8.7050 | 69.1871 | 134.8241 | 3.8832 | 155.4243 | 179.8905 | 132.4290 | -1.1745 | 0.3819 |
| Tb927.10.6920 | 181.3823 | 297.1123 | 186.3951 | 167.3122 | 146.9782 | 172.4592 | 0.4458 | 0.3819 |
| Tb927.3.5020 | 158.9433 | 229.7003 | 213.5777 | 184.0435 | 142.4697 | 78.9639 | 0.5708 | 0.3817 |
| Tb927.11.7070 | 72.9269 | 411.9624 | 89.3143 | 137.8124 | 56.3567 | 100.0757 | 0.9611 | 0.3809 |
| Tb927.10.5750 | 9.3496 | 74.9023 | 87.3727 | 108.7530 | 108.2048 | 111.0429 | -0.9383 | 0.3807 |
| Tb927.1.2470 | 28.0488 | 9.9870 | 5.8248 | 10.1268 | 4.9594 | 5.2094 | 1.1261 | 0.3802 |
| Tb927.1.2530 | 26.1789 | 7.4902 | 7.7665 | 9.6865 | 3.6068 | 5.7578 | 1.1364 | 0.3801 |
| Tb927.3.4970 | 1.8699 | 159.7915 | 62.1317 | 184.9241 | 170.4226 | 192.2002 | -1.2956 | 0.3774 |
| Tb927.10.8020 | 22.4390 | 154.7980 | 83.4895 | 125.4842 | 228.5826 | 126.1228 | -0.8868 | 0.3774 |
| Tb927.7.4060 | 168.2929 | 209.7263 | 170.8622 | 163.7899 | 130.7475 | 122.5585 | 0.3945 | 0.3759 |
| Tb927.11.10470 | 317.8865 | 94.8762 | 182.5119 | 223.2298 | 365.1912 | 360.5467 | -0.6698 | 0.3755 |
| Tb927.11.12425 | 3.7398 | 19.9739 | 50.4820 | 69.5667 | 59.5126 | 29.8856 | -1.0971 | 0.3754 |
| Tb927.10.7760 | 22.4390 | 44.9414 | 5.8248 | 43.5892 | 60.4143 | 35.0950 | -0.9423 | 0.3744 |
| Tb927.11.13250 | 282.3580 | 237.1905 | 227.1690 | 269.0205 | 369.6997 | 329.5644 | -0.3741 | 0.3735 |
| Tb927.11.6090 | 123.4148 | 77.3990 | 205.8113 | 182.2823 | 263.7492 | 173.0076 | -0.6022 | 0.3719 |
| Tb927.7.6720 | 216.9108 | 172.2752 | 139.7963 | 374.2511 | 189.3584 | 207.0059 | -0.5420 | 0.3719 |
| Tb927.10.10960 | 13.0894 | 17.4772 | 3.8832 | 30.3804 | 20.7393 | 15.0799 | -0.9586 | 0.3718 |
| Tb927.10.6380 | 218.7807 | 137.3208 | 425.2138 | 418.2806 | 360.6827 | 415.1086 | -0.6098 | 0.3703 |
| Tb927.4.5100 | 57.9675 | 32.4576 | 95.1392 | 48.4325 | 39.6751 | 26.3213 | 0.7065 | 0.3703 |
| Tb927.9.2260 | 274.8783 | 37.4511 | 93.1975 | 278.7070 | 257.4373 | 208.1026 | -0.8721 | 0.3703 |
| Tb927.11.10320 | 59.8375 | 222.2100 | 104.8472 | 238.1998 | 162.3072 | 220.7149 | -0.6891 | 0.3659 |
| Tb927.10.14720 | 18.6992 | 24.9674 | 3.8832 | 12.7686 | 4.5085 | 3.0160 | 1.2260 | 0.3651 |
| Tb927.10.4190 | 67.3171 | 4.9935 | 21.3578 | 48.4325 | 80.2519 | 64.4323 | -1.0311 | 0.3643 |
| Tb927.11.13440 | 1.8699 | 22.4707 | 11.6497 | 44.4698 | 37.8717 | 5.7578 | -1.3093 | 0.3635 |
| Tb927.11.4660 | 194.4717 | 107.3599 | 1.9416 | 254.9310 | 216.8605 | 265.4063 | -1.2789 | 0.3635 |
| Tb927.8.5870 | 108.4554 | 19.9739 | 34.9491 | 33.9027 | 30.2072 | 25.7729 | 0.8710 | 0.3635 |
| Tb927.5.3500 | 80.4066 | 244.6807 | 143.6796 | 241.2819 | 267.3560 | 201.7965 | -0.6044 | 0.3635 |
| Tb927.9.5220 | 18.6992 | 9.9870 | 163.0957 | 147.0587 | 103.2454 | 181.2330 | -1.1664 | 0.3629 |
| Tb927.11.15810 | 99.1058 | 9.9870 | 116.4969 | 129.8871 | 157.7987 | 147.2347 | -0.9411 | 0.3620 |
| Tb927.5.4030 | 56.0976 | 129.8306 | 83.4895 | 61.2011 | 67.6280 | 53.4651 | 0.5569 | 0.3616 |
| Tb927.10.10880 | 5.6098 | 4.9935 | 97.0808 | 94.2232 | 84.3096 | 84.4475 | -1.2826 | 0.3613 |

| | | | | | | | | |
|---|---|---|---|---|---|---|---|---|
| Tb927.7.6280 | 13.0894 | 77.3990 | 5.8248 | 87.6188 | 50.0447 | 67.4483 | -1.1070 | 0.3605 |
| Tb927.10.13130 | 108.4554 | 17.4772 | 38.8323 | 17.1715 | 26.1495 | 42.4979 | 0.9455 | 0.3602 |
| Tb927.6.3930 | 80.4066 | 102.3664 | 67.9565 | 81.4546 | 38.3225 | 47.1590 | 0.5844 | 0.3593 |
| Tb927.5.3310 | 323.4963 | 207.2296 | 384.4399 | 311.7291 | 513.9728 | 458.4290 | -0.4868 | 0.3584 |
| Tb927.1.2380 | 86.0163 | 57.4251 | 31.0658 | 44.0295 | 40.5768 | 23.5795 | 0.6938 | 0.3579 |
| Tb927.10.7620 | 56.0976 | 69.9088 | 17.4745 | 89.8203 | 61.3161 | 84.1733 | -0.7213 | 0.3573 |
| Tb927.4.1630 | 20.5691 | 44.9414 | 213.5777 | 156.3049 | 188.0058 | 208.1026 | -0.9831 | 0.3567 |
| Tb927.11.11560 | 29.9187 | 67.4120 | 69.8982 | 64.2831 | 103.2454 | 86.3667 | -0.6078 | 0.3567 |
| Tb927.5.2900 | 114.0652 | 52.4316 | 17.4745 | 167.3122 | 99.6386 | 72.3835 | -0.8804 | 0.3565 |
| Tb927.11.15290 | 59.8375 | 7.4902 | 36.8907 | 61.2011 | 31.1089 | 117.3491 | -0.9994 | 0.3554 |
| Tb927.6.2200 | 9.3496 | 2.4967 | 29.1242 | 19.3730 | 46.8887 | 22.7569 | -1.1004 | 0.3543 |
| Tb927.3.5620 | 33.6586 | 69.9088 | 143.6796 | 109.6335 | 157.7987 | 138.7351 | -0.7154 | 0.3540 |
| Tb927.10.3210 | 1.8699 | 64.9153 | 1.9416 | 50.1937 | 69.4314 | 64.4323 | -1.4389 | 0.3539 |
| Tb927.10.16120 | 138.3741 | 17.4772 | 165.0373 | 224.5506 | 153.7410 | 217.9731 | -0.8896 | 0.3531 |
| Tb927.11.15740 | 158.9433 | 222.2100 | 219.4026 | 228.0730 | 271.8646 | 276.3735 | -0.3726 | 0.3531 |
| Tb927.3.4000 | 3.7398 | 7.4902 | 3.8832 | 5.2835 | 11.7222 | 15.6283 | -1.1429 | 0.3500 |
| Tb927.7.4870 | 11.2195 | 2.4967 | 50.4820 | 50.1937 | 52.2990 | 37.0143 | -1.1068 | 0.3497 |
| Tb927.9.13020 | 145.8538 | 19.9739 | 48.5404 | 168.1928 | 109.1065 | 114.8814 | -0.8647 | 0.3497 |
| Tb927.3.3280 | 153.3335 | 94.8762 | 52.4236 | 154.1034 | 136.1577 | 159.5728 | -0.5801 | 0.3486 |
| Tb927.11.4850 | 293.5775 | 227.2035 | 219.4026 | 165.5511 | 142.4697 | 239.0850 | 0.4357 | 0.3477 |
| Tb927.9.13240 | 1.8699 | 2.4967 | 1.9416 | 0.4403 | 0.9017 | 0.2742 | 1.9915 | 0.3477 |
| Tb927.9.9550 | 7.4797 | 229.7003 | 215.5193 | 307.7665 | 348.5096 | 313.3878 | -1.1004 | 0.3468 |
| Tb927.10.15840 | 186.9921 | 34.9544 | 143.6796 | 55.9175 | 92.8758 | 65.5290 | 0.7753 | 0.3467 |
| Tb927.1.2400 | 71.0570 | 52.4316 | 38.8323 | 35.2236 | 47.7905 | 22.7569 | 0.6230 | 0.3467 |
| Tb927.8.2810 | 280.4881 | 12.4837 | 120.3802 | 244.8042 | 277.7257 | 321.6132 | -1.0272 | 0.3450 |
| Tb927.10.3250 | 24.3090 | 87.3860 | 232.9939 | 155.4243 | 249.7727 | 236.6174 | -0.8963 | 0.3450 |
| Tb927.3.4570 | 57.9675 | 19.9739 | 31.0658 | 48.8728 | 67.1771 | 55.9327 | -0.6445 | 0.3450 |
| Tb927.11.12640 | 5.6098 | 981.2196 | 1436.7955 | 303.3635 | 374.2083 | 249.5038 | 1.3863 | 0.3450 |
| Tb927.3.1120 | 175.7725 | 367.0211 | 345.6076 | 420.4821 | 389.5373 | 413.7377 | -0.4639 | 0.3445 |
| Tb927.3.3330 | 3.7398 | 22.4707 | 3.8832 | 11.8880 | 28.4038 | 22.4828 | -1.1021 | 0.3427 |
| Tb927.7.460 | 327.2361 | 754.0161 | 481.5207 | 818.9494 | 762.8438 | 611.9698 | -0.4908 | 0.3427 |
| Tb927.9.9390 | 13.0894 | 4.9935 | 5.8248 | 21.1342 | 18.0341 | 8.7738 | -0.9790 | 0.3422 |
| Tb927.10.2870 | 39.2683 | 77.3990 | 69.8982 | 126.8051 | 115.4185 | 50.1749 | -0.6510 | 0.3418 |
| Tb927.10.10480 | 1.8699 | 4.9935 | 5.8248 | 1.7612 | 0.9017 | 1.9193 | 1.4462 | 0.3416 |
| Tb927.11.15750 | 3964.2317 | 3839.9893 | 4242.4301 | 5161.1423 | 4443.1596 | 4766.0715 | -0.2544 | 0.3414 |
| Tb927.6.510 | 39.2683 | 164.7850 | 110.6721 | 62.9622 | 75.2925 | 56.2069 | 0.6899 | 0.3411 |
| Tb927.11.7150 | 3.7398 | 49.9348 | 112.6137 | 96.4247 | 140.6662 | 114.6073 | -1.0808 | 0.3408 |
| Tb927.11.13860 | 43.0082 | 9.9870 | 33.0075 | 22.0148 | 79.8010 | 58.1262 | -0.8831 | 0.3406 |
| Tb927.6.350 | 299.1873 | 154.7980 | 112.6137 | 294.9979 | 317.4007 | 224.5534 | -0.5608 | 0.3406 |
| Tb927.6.1450 | 1.8699 | 99.8697 | 196.1032 | 193.2897 | 302.9734 | 205.6350 | -1.2370 | 0.3394 |
| Tb927.10.15160 | 46.7480 | 72.4055 | 114.5553 | 193.7300 | 66.2754 | 116.5265 | -0.6878 | 0.3392 |
| Tb927.11.950 | 102.8456 | 94.8762 | 155.3292 | 147.4989 | 172.6768 | 152.7183 | -0.4182 | 0.3387 |
| Tb927.7.1110 | 198.2116 | 309.5960 | 102.9056 | 372.4899 | 240.7557 | 298.3079 | -0.5809 | 0.3382 |
| Tb927.11.12600 | 1.8699 | 49.9348 | 77.6646 | 76.1711 | 95.1301 | 106.9302 | -1.1060 | 0.3378 |
| Tb927.8.3470 | 11.2195 | 139.8176 | 120.3802 | 154.5437 | 197.4738 | 161.2179 | -0.9225 | 0.3377 |
| Tb927.11.18290 | 5.6098 | 7.4902 | 3.8832 | 0.8806 | 0.4509 | 4.3869 | 1.5224 | 0.3375 |
| Tb927.4.980 | 104.7156 | 9.9870 | 147.5628 | 46.6713 | 48.6922 | 40.0303 | 0.9587 | 0.3358 |
| Tb927.2.5750 | 1.8699 | 209.7263 | 102.9056 | 209.1403 | 276.8239 | 247.5846 | -1.2247 | 0.3352 |
| Tb927.7.5770 | 1.8699 | 69.9088 | 40.7739 | 93.7829 | 86.5638 | 58.1262 | -1.0915 | 0.3346 |
| Tb927.1.1630 | 33.6586 | 54.9283 | 19.4162 | 33.4624 | 12.6239 | 16.1766 | 0.7874 | 0.3346 |
| Tb927.11.10020 | 43.0082 | 506.8386 | 256.2933 | 615.0926 | 405.7680 | 468.8479 | -0.8878 | 0.3341 |
| Tb927.5.890 | 33.6586 | 4.9935 | 33.0075 | 34.3430 | 56.8075 | 38.9336 | -0.8419 | 0.3337 |
| Tb927.10.7675 | 3242.4423 | 3028.5481 | 4147.2909 | 3214.5965 | 2576.6268 | 2516.6985 | 0.3267 | 0.3332 |
| Tb927.8.1040 | 29.9187 | 114.8501 | 87.3727 | 159.3869 | 109.5574 | 98.4306 | -0.6681 | 0.3325 |
| Tb927.7.1490 | 87.8863 | 74.9023 | 40.7739 | 64.2831 | 131.6492 | 109.6720 | -0.5874 | 0.3321 |
| Tb927.11.15590 | 7.4797 | 72.4055 | 42.7155 | 7.4850 | 19.8375 | 31.5307 | 1.0477 | 0.3317 |
| Tb927.11.270 | 13.0894 | 272.1449 | 180.5703 | 224.9909 | 344.0011 | 358.9017 | -0.9965 | 0.3317 |
| Tb927.11.14780 | 26.1789 | 67.4120 | 34.9491 | 62.9622 | 60.8652 | 65.8032 | -0.5771 | 0.3317 |
| Tb927.10.5990 | 213.1709 | 57.4251 | 246.5852 | 92.4620 | 113.1642 | 119.5425 | 0.6727 | 0.3311 |
| Tb927.9.12000 | 33.6586 | 34.9544 | 44.6572 | 58.1190 | 51.8481 | 47.7073 | -0.4738 | 0.3303 |
| Tb927.9.13780 | 287.9678 | 234.6938 | 524.2362 | 447.3401 | 522.0882 | 486.1212 | -0.4739 | 0.3302 |
| Tb927.7.3470 | 18.6992 | 94.8762 | 1.9416 | 78.3726 | 120.8287 | 62.5130 | -1.1904 | 0.3299 |
| Tb927.10.10150 | 5.6098 | 2.4967 | 27.1826 | 41.8281 | 8.1154 | 31.8049 | -1.1977 | 0.3298 |
| Tb927.11.11290 | 13.0894 | 29.9609 | 73.7814 | 46.2310 | 77.5468 | 80.3348 | -0.8033 | 0.3295 |
| Tb927.2.5190 | 258.0490 | 187.2557 | 73.7814 | 235.5580 | 275.4714 | 271.1641 | -0.5917 | 0.3295 |
| Tb927.9.6250 | 82.2765 | 4.9935 | 126.2050 | 163.7899 | 145.1748 | 119.8167 | -1.0010 | 0.3292 |
| Tb927.7.1400 | 95.3660 | 27.4642 | 60.1901 | 68.6861 | 128.9441 | 92.9470 | -0.6581 | 0.3285 |
| Tb927.7.1310 | 33.6586 | 194.7459 | 79.6062 | 140.4542 | 191.6127 | 181.5072 | -0.7443 | 0.3277 |
| Tb927.5.2060 | 1.8699 | 89.8827 | 196.1032 | 157.1854 | 252.9287 | 253.8907 | -1.2061 | 0.3269 |
| Tb927.7.1172 | 28.0488 | 22.4707 | 1.9416 | 58.9996 | 18.4850 | 31.2565 | -1.0550 | 0.3267 |
| Tb927.8.7850 | 86.0163 | 2.4967 | 11.6497 | 129.8871 | 58.1601 | 45.5139 | -1.2125 | 0.3258 |
| Tb927.10.4210 | 99.1058 | 27.4642 | 23.2994 | 114.0365 | 79.8010 | 63.8839 | -0.7745 | 0.3252 |
| Tb927.8.2840 | 3.7398 | 139.8176 | 54.3652 | 191.9688 | 106.8522 | 120.3650 | -1.0886 | 0.3250 |
| Tb927.7.2110 | 143.9839 | 24.9674 | 1.9416 | 187.5658 | 118.1236 | 96.2372 | -1.2304 | 0.3249 |
| Tb927.3.800 | 57.9675 | 14.9805 | 269.8846 | 253.6101 | 218.2130 | 212.7637 | -0.9950 | 0.3249 |

| | | | | | | | | |
|---|---|---|---|---|---|---|---|---|
| Tb927.4.4810 | 145.8538 | 14.9805 | 165.0373 | 264.6175 | 138.4120 | 201.5223 | -0.8876 | 0.3249 |
| Tb927.7.1960 | 52.3578 | 52.4316 | 13.5913 | 54.5966 | 68.9806 | 65.5290 | -0.6814 | 0.3249 |
| Tb927.7.2190 | 28.0488 | 62.4186 | 120.3802 | 111.3947 | 112.2625 | 109.3978 | -0.6591 | 0.3249 |
| Tb927.10.10570 | 3.7398 | 7.4902 | 5.8248 | 2.6418 | 1.3526 | 3.2902 | 1.1977 | 0.3249 |
| Tb927.6.1870 | 82.2765 | 39.9479 | 15.5329 | 60.3205 | 122.6321 | 57.3036 | -0.7988 | 0.3249 |
| Tb927.3.4680 | 3.7398 | 119.8436 | 44.6572 | 82.7755 | 117.6727 | 149.9765 | -1.0663 | 0.3248 |
| Tb927.3.4790 | 353.4150 | 182.2622 | 207.7529 | 337.7065 | 311.0888 | 354.5148 | -0.4300 | 0.3248 |
| Tb927.11.11150 | 241.2198 | 4.9935 | 386.3815 | 151.9019 | 31.1089 | 81.9798 | 1.2565 | 0.3248 |
| Tb927.8.6510 | 5.6098 | 87.3860 | 85.4311 | 7.4850 | 36.5191 | 37.2885 | 1.1300 | 0.3241 |
| Tb927.11.5850 | 5.6098 | 57.4251 | 40.7739 | 68.2458 | 49.1430 | 71.0126 | -0.8709 | 0.3230 |
| Tb927.11.12480 | 1047.1555 | 172.2752 | 227.1690 | 247.4460 | 343.0994 | 234.6981 | 0.8108 | 0.3230 |
| Tb927.10.11360 | 97.2359 | 19.9739 | 64.0733 | 102.5888 | 87.9164 | 100.6241 | -0.6739 | 0.3206 |
| Tb927.3.920 | 24.3090 | 27.4642 | 5.8248 | 62.9622 | 29.7563 | 16.1766 | -0.9250 | 0.3203 |
| Tb927.3.5100 | 24.3090 | 207.2296 | 11.6497 | 74.4099 | 272.3154 | 181.2330 | -1.1243 | 0.3199 |
| Tb927.11.485 | 71.0570 | 87.3860 | 157.2709 | 171.7152 | 168.1683 | 112.9622 | -0.5181 | 0.3199 |
| Tb927.10.4740 | 74.7968 | 37.4511 | 50.4820 | 58.5593 | 104.1471 | 75.1253 | -0.5394 | 0.3186 |
| Tb927.10.3990 | 20.5691 | 2.4967 | 19.4162 | 43.5892 | 29.7563 | 12.3381 | -0.9887 | 0.3186 |
| Tb927.6.3630 | 286.0979 | 214.7198 | 324.2498 | 513.8247 | 309.2854 | 295.0177 | -0.4366 | 0.3184 |
| Tb927.3.4520 | 403.9028 | 479.3745 | 518.4114 | 547.7274 | 605.9469 | 552.7470 | -0.2841 | 0.3179 |
| Tb927.10.11270 | 82.2765 | 14.9805 | 31.0658 | 77.0517 | 67.6280 | 71.0126 | -0.7378 | 0.3167 |
| Tb927.3.5140 | 44.8781 | 94.8762 | 60.1901 | 40.9475 | 133.9034 | 148.6056 | -0.6998 | 0.3162 |
| Tb927.7.2630 | 484.3094 | 768.9966 | 968.8662 | 663.5251 | 533.8103 | 446.0909 | 0.4352 | 0.3162 |
| Tb927.6.3490 | 33.6586 | 62.4186 | 7.7665 | 43.5892 | 68.0789 | 70.1901 | -0.8209 | 0.3154 |
| Tb927.10.1040 | 13.0894 | 52.4316 | 42.7155 | 47.9922 | 57.7092 | 64.9807 | -0.6691 | 0.3154 |
| Tb927.2.1380 | 35.5285 | 107.3599 | 73.7814 | 132.0886 | 125.7881 | 71.5610 | -0.6107 | 0.3154 |
| Tb927.10.6680 | 29.9187 | 114.8501 | 13.5913 | 76.6114 | 59.5126 | 160.9437 | -0.9184 | 0.3143 |
| Tb927.11.11330 | 18.6992 | 44.9414 | 67.9565 | 46.2310 | 77.0959 | 85.8184 | -0.6710 | 0.3143 |
| Tb927.11.14800 | 71.0570 | 2.4967 | 31.0658 | 36.5445 | 117.6727 | 65.5290 | -1.0611 | 0.3137 |
| Tb927.11.2600 | 46.7480 | 54.9283 | 106.7889 | 181.4017 | 64.4720 | 84.9958 | -0.6641 | 0.3133 |
| Tb927.10.12400 | 9.3496 | 7.4902 | 46.5988 | 0.4403 | 19.8375 | 2.7418 | 1.4719 | 0.3129 |
| Tb927.8.5910 | 123.4148 | 44.9414 | 151.4460 | 129.4468 | 211.4502 | 145.0412 | -0.5979 | 0.3105 |
| Tb927.11.13990 | 76.6667 | 67.4120 | 34.9491 | 106.9918 | 114.9676 | 50.1749 | -0.6039 | 0.3105 |
| Tb927.7.3025 | 3.7398 | 37.4511 | 19.4162 | 62.9622 | 30.6580 | 22.2086 | -0.9508 | 0.3101 |
| Tb927.10.2440 | 222.5206 | 7.4902 | 174.7454 | 357.5198 | 255.6338 | 200.1514 | -1.0040 | 0.3098 |
| Tb927.8.8330 | 13.0894 | 14.9805 | 21.3578 | 31.7013 | 27.0512 | 18.9184 | -0.6461 | 0.3098 |
| Tb927.10.14920 | 4551.3867 | 4951.0395 | 5898.6282 | 4448.7444 | 4323.6835 | 4063.8965 | 0.2628 | 0.3098 |
| Tb927.10.10470 | 3.7398 | 9.9870 | 3.8832 | 2.2015 | 2.2543 | 3.2902 | 1.1432 | 0.3093 |
| Tb927.7.6010 | 1.8699 | 34.9544 | 50.4820 | 10.1268 | 14.4273 | 16.7250 | 1.0759 | 0.3090 |
| Tb927.5.710 | 28.0488 | 7.4902 | 34.9491 | 56.3578 | 22.5427 | 43.8688 | -0.7855 | 0.3090 |
| Tb927.5.1010 | 72.9269 | 7.4902 | 1.9416 | 39.6266 | 68.0789 | 80.8831 | -1.1873 | 0.3082 |
| Tb927.9.12830 | 273.0084 | 174.7719 | 104.8472 | 255.3713 | 199.7280 | 339.9832 | -0.5245 | 0.3082 |
| Tb927.8.2140 | 405.7728 | 124.8371 | 176.6870 | 84.9770 | 188.0058 | 179.8621 | 0.6450 | 0.3082 |
| Tb927.8.1860 | 946.1798 | 938.7750 | 557.2437 | 649.4357 | 636.6049 | 614.1633 | 0.3616 | 0.3080 |
| Tb927.9.4450 | 488.0493 | 813.9379 | 1825.1187 | 864.2998 | 685.7479 | 495.4433 | 0.6126 | 0.3076 |
| Tb927.3.1100 | 170.1628 | 129.8306 | 46.5988 | 106.5515 | 64.9229 | 46.6106 | 0.6691 | 0.3074 |
| Tb927.11.11500 | 16.8293 | 169.7785 | 161.1541 | 282.2293 | 136.1577 | 208.6510 | -0.8528 | 0.3072 |
| Tb927.4.3690 | 138.3741 | 34.9544 | 7.7665 | 143.0960 | 78.8993 | 133.7999 | -0.9709 | 0.3071 |
| Tb927.11.1600 | 196.3417 | 49.9348 | 149.5044 | 227.1924 | 187.1041 | 185.0715 | -0.5936 | 0.3066 |
| Tb927.10.10930 | 11.2195 | 19.9739 | 5.8248 | 21.5745 | 22.9935 | 16.7250 | -0.7520 | 0.3064 |
| Tb927.10.10140 | 50.4879 | 436.9299 | 71.8398 | 411.2359 | 340.8451 | 269.5190 | -0.8727 | 0.3063 |
| Tb927.9.13510 | 110.3253 | 62.4186 | 99.0224 | 195.0508 | 96.4826 | 101.1724 | -0.5260 | 0.3063 |
| Tb927.10.11460 | 41.1383 | 19.9739 | 1.9416 | 18.4924 | 0.4509 | 0.2742 | 1.7202 | 0.3061 |
| Tb927.6.4270 | 5.6098 | 54.9283 | 36.8907 | 40.9475 | 64.4720 | 67.4483 | -0.8393 | 0.3055 |
| Tb927.8.8280 | 162.6831 | 7.4902 | 104.8472 | 45.3504 | 65.8246 | 27.9664 | 0.9879 | 0.3055 |
| Tb927.9.9200 | 74.7968 | 59.9218 | 124.2634 | 121.5215 | 111.8116 | 121.1876 | -0.4478 | 0.3055 |
| Tb927.8.880 | 93.4960 | 32.4576 | 87.3727 | 39.6266 | 70.3331 | 17.8217 | 0.7471 | 0.3040 |
| Tb927.9.6910 | 5.6098 | 47.4381 | 58.2485 | 62.0816 | 61.7669 | 73.2061 | -0.8295 | 0.3040 |
| Tb927.10.8870 | 63.5773 | 207.2296 | 194.1616 | 227.1924 | 233.5420 | 220.7149 | -0.5544 | 0.3040 |
| Tb927.2.2470 | 1.8699 | 14.9805 | 122.3218 | 144.8572 | 82.5062 | 90.7536 | -1.1898 | 0.3036 |
| Tb927.3.3410 | 226.2604 | 394.4852 | 46.5988 | 90.2605 | 139.3137 | 158.2019 | 0.7810 | 0.3028 |
| Tb927.7.6810 | 250.5694 | 99.8697 | 184.4535 | 81.0143 | 165.4632 | 121.4618 | 0.5430 | 0.3023 |
| Tb927.8.1600 | 153.3335 | 119.8436 | 231.0523 | 221.9089 | 201.0806 | 246.4879 | -0.4060 | 0.3019 |
| Tb927.8.8110 | 26.1789 | 39.9479 | 58.2485 | 32.5819 | 23.8952 | 28.5147 | 0.5487 | 0.3019 |
| Tb927.3.5030 | 198.2116 | 109.8567 | 231.0523 | 157.6257 | 140.6662 | 84.7216 | 0.4974 | 0.3016 |
| Tb927.11.6390 | 220.6506 | 237.1905 | 56.3069 | 352.6766 | 253.3796 | 197.6838 | -0.6459 | 0.3012 |
| Tb927.1.560 | 119.6749 | 189.7524 | 149.5044 | 178.7599 | 168.1683 | 258.8260 | -0.4049 | 0.3012 |
| Tb927.10.14615 | 373.9841 | 19.9739 | 275.7094 | 114.4768 | 137.5103 | 105.0110 | 0.9095 | 0.3010 |
| Tb927.6.610 | 33.6586 | 17.4772 | 97.0808 | 42.7087 | 100.5403 | 114.8814 | -0.7948 | 0.3008 |
| Tb927.10.14740 | 3.7398 | 37.4511 | 33.0075 | 4.8432 | 14.8782 | 16.7250 | 1.0144 | 0.3008 |
| Tb927.7.6855 | 172.0327 | 29.9609 | 48.5404 | 76.6114 | 41.0277 | 21.1119 | 0.8583 | 0.2992 |
| Tb927.6.1080 | 35.5285 | 149.8045 | 7.7665 | 158.9466 | 102.7946 | 111.0429 | -0.9568 | 0.2990 |
| Tb927.10.6220 | 14.9594 | 62.4186 | 199.9864 | 174.3570 | 129.3949 | 204.5383 | -0.8730 | 0.2985 |
| Tb927.6.1170 | 65.4472 | 112.3534 | 209.6945 | 43.1489 | 113.6150 | 90.4794 | 0.6484 | 0.2984 |
| Tb927.8.2470 | 93.4960 | 37.4511 | 66.0149 | 111.3947 | 81.1536 | 88.0118 | -0.5011 | 0.2978 |
| Tb927.10.7740 | 267.3986 | 579.2442 | 99.0224 | 195.9314 | 193.4161 | 203.9899 | 0.6704 | 0.2969 |

| | | | | | | | | |
|---|---|---|---|---|---|---|---|---|
| Tb927.2.4550 | 1.8699 | 24.9674 | 31.0658 | 7.0447 | 82.5062 | 40.0303 | -1.1669 | 0.2966 |
| Tb927.3.2610 | 1.8699 | 119.8436 | 108.7305 | 158.9466 | 161.8563 | 157.6535 | -1.0566 | 0.2954 |
| Tb927.10.14990 | 5.6098 | 137.3208 | 87.3727 | 68.6861 | 20.7393 | 21.3860 | 1.0529 | 0.2938 |
| Tb927.8.3390 | 16.8293 | 62.4186 | 5.8248 | 51.0743 | 48.2413 | 53.4651 | -0.8636 | 0.2938 |
| Tb927.5.1280 | 183.2522 | 39.9479 | 332.0163 | 262.8563 | 394.9475 | 271.1641 | -0.7400 | 0.2933 |
| Tb927.10.12050 | 280.4881 | 329.5700 | 124.2634 | 313.4903 | 311.5397 | 399.2061 | -0.4821 | 0.2933 |
| Tb927.9.10580 | 192.6018 | 257.1644 | 132.0299 | 322.2962 | 252.9287 | 205.0867 | -0.4260 | 0.2933 |
| Tb927.9.8620 | 14.9594 | 119.8436 | 831.0115 | 136.9319 | 163.6598 | 148.0572 | 1.1066 | 0.2907 |
| Tb927.11.1730 | 43.0082 | 77.3990 | 19.4162 | 40.9475 | 70.3331 | 114.8814 | -0.7042 | 0.2892 |
| Tb927.6.4760 | 471.2200 | 74.9023 | 578.6014 | 352.2363 | 170.8734 | 127.2195 | 0.7918 | 0.2891 |
| Tb927.5.4220 | 5.6098 | 17.4772 | 7.7665 | 5.7238 | 5.4102 | 5.4836 | 0.8640 | 0.2891 |
| Tb927.9.12980 | 16.8293 | 4.9935 | 23.2994 | 18.9327 | 27.5021 | 29.6114 | -0.7314 | 0.2890 |
| Tb927.11.3760 | 89.7562 | 27.4642 | 15.5329 | 75.7308 | 114.9676 | 41.4012 | -0.7994 | 0.2890 |
| Tb927.11.8165 | 117.8050 | 12.4837 | 73.7814 | 14.5297 | 48.6922 | 47.7073 | 0.8839 | 0.2884 |
| Tb927.4.4410 | 3.7398 | 324.5765 | 56.3069 | 323.6171 | 213.2536 | 302.6948 | -1.1295 | 0.2875 |
| Tb927.8.7440 | 125.2847 | 44.9414 | 19.4162 | 153.6631 | 83.8587 | 82.8024 | -0.7523 | 0.2875 |
| Tb927.11.13640 | 102.8456 | 247.1775 | 15.5329 | 282.6696 | 197.0229 | 181.5072 | -0.8586 | 0.2874 |
| Tb927.10.11180 | 14.9594 | 14.9805 | 1.9416 | 12.3283 | 27.9529 | 18.9184 | -0.9037 | 0.2873 |
| Tb927.2.2180 | 110.3253 | 244.6807 | 605.7841 | 94.6635 | 221.8198 | 264.0354 | 0.7268 | 0.2861 |
| Tb927.6.3790 | 29.9187 | 64.9153 | 19.4162 | 71.3278 | 61.3161 | 41.1270 | -0.6184 | 0.2830 |
| Tb927.7.3690 | 3.7398 | 97.3729 | 79.6062 | 129.4468 | 89.2690 | 123.6552 | -0.9263 | 0.2826 |
| Tb927.9.9280 | 24.3090 | 32.4576 | 153.3876 | 63.4025 | 160.0529 | 146.9605 | -0.8149 | 0.2825 |
| Tb927.4.840 | 3.7398 | 87.3860 | 157.2709 | 216.6253 | 158.7004 | 117.6232 | -0.9893 | 0.2825 |
| Tb927.11.16370 | 69.1871 | 7.4902 | 184.4535 | 249.2072 | 128.0423 | 123.3810 | -0.9352 | 0.2825 |
| Tb927.3.4920 | 7.4797 | 109.8567 | 27.1826 | 73.9696 | 79.3502 | 112.1396 | -0.8889 | 0.2825 |
| Tb927.9.7285 | 65.4472 | 19.9739 | 9.7081 | 51.0743 | 33.3631 | 83.8991 | -0.8177 | 0.2821 |
| Tb927.10.1550 | 194.4717 | 44.9414 | 50.4820 | 29.4998 | 69.4314 | 74.0286 | 0.7481 | 0.2820 |
| Tb927.3.5520 | 430.0817 | 287.1253 | 238.8187 | 586.9137 | 321.4584 | 381.1102 | -0.4308 | 0.2818 |
| Tb927.10.10870 | 398.2931 | 347.0471 | 7.7665 | 107.8724 | 110.9099 | 151.3474 | 1.0243 | 0.2807 |
| Tb927.2.3620 | 78.5367 | 64.9153 | 1.9416 | 108.7530 | 82.5062 | 92.3987 | -0.9659 | 0.2803 |
| Tb927.10.6820 | 5.6098 | 7.4902 | 267.9430 | 225.8715 | 182.5956 | 245.6653 | -1.2171 | 0.2801 |
| Tb927.11.7840 | 5.6098 | 74.9023 | 1.9416 | 32.1416 | 63.5703 | 86.9151 | -1.1627 | 0.2799 |
| Tb927.6.2430 | 59.8375 | 42.4446 | 151.4460 | 113.1559 | 146.9782 | 119.8167 | -0.5776 | 0.2789 |
| Tb927.11.10220 | 14.9594 | 14.9805 | 40.7739 | 44.0295 | 26.6003 | 40.5786 | -0.6453 | 0.2788 |
| Tb927.7.5945 | 147.7237 | 29.9609 | 11.6497 | 105.2306 | 115.4185 | 124.7519 | -0.8630 | 0.2786 |
| Tb927.1.4920 | 1.8699 | 39.9479 | 19.4162 | 51.5146 | 34.7157 | 28.5147 | -0.9233 | 0.2783 |
| Tb927.7.7180 | 190.7319 | 329.5700 | 141.7379 | 362.3631 | 266.0035 | 269.5190 | -0.4430 | 0.2776 |
| Tb927.8.2420 | 44.8781 | 139.8176 | 221.3442 | 260.2146 | 197.4738 | 165.8789 | -0.6194 | 0.2775 |
| Tb927.6.5060 | 13.0894 | 32.4576 | 62.1317 | 17.6118 | 101.4420 | 73.7544 | -0.8405 | 0.2762 |
| Tb927.10.14730 | 355.2849 | 12.4837 | 279.5926 | 114.9171 | 122.6321 | 104.7368 | 0.9211 | 0.2760 |
| Tb927.10.340 | 5.6098 | 112.3534 | 60.1901 | 50.6340 | 157.3478 | 128.5904 | -0.9239 | 0.2755 |
| Tb927.11.12980 | 46.7480 | 77.3990 | 33.0075 | 96.4247 | 70.3331 | 55.9327 | -0.5116 | 0.2748 |
| Tb927.11.11530 | 149.5936 | 57.4251 | 42.7155 | 15.8506 | 66.2754 | 66.0774 | 0.7543 | 0.2729 |
| Tb927.11.17015 | 52.3578 | 84.8892 | 1.9416 | 107.4321 | 82.5062 | 78.4155 | -0.9526 | 0.2729 |
| Tb927.10.11230 | 661.9519 | 357.0341 | 254.3516 | 484.3249 | 717.7585 | 556.0371 | -0.4646 | 0.2729 |
| Tb927.3.4030 | 1520.2454 | 3707.6620 | 2034.8132 | 1972.9635 | 1651.0249 | 1782.9928 | 0.4253 | 0.2722 |
| Tb927.9.9940 | 97.2359 | 357.0341 | 29.1242 | 278.2667 | 295.7598 | 263.4870 | -0.7965 | 0.2717 |
| Tb927.10.8630 | 28.0488 | 24.9674 | 69.8982 | 42.2684 | 92.8758 | 54.8360 | -0.6215 | 0.2717 |
| Tb927.10.4800 | 117.8050 | 4.9935 | 15.5329 | 112.7156 | 73.0382 | 88.0118 | -0.9777 | 0.2714 |
| Tb927.2.2270 | 143.9839 | 32.4576 | 5.8248 | 50.1937 | 194.3178 | 119.2683 | -0.9939 | 0.2710 |
| Tb927.11.6770 | 50.4879 | 192.2491 | 229.1106 | 158.9466 | 318.3025 | 247.3104 | -0.6203 | 0.2709 |
| Tb927.11.11550 | 33.6586 | 77.3990 | 50.4820 | 53.7160 | 91.5232 | 81.1573 | -0.4973 | 0.2709 |
| Tb927.5.2030 | 67.3171 | 17.4772 | 29.1242 | 4.4030 | 34.7157 | 22.7569 | 0.8863 | 0.2709 |
| Tb927.6.2240 | 226.2604 | 7.4902 | 203.8696 | 315.6918 | 263.2983 | 242.6493 | -0.9063 | 0.2700 |
| Tb927.11.5240 | 330.9759 | 92.3795 | 157.2709 | 253.6101 | 287.1936 | 296.6628 | -0.5252 | 0.2696 |
| Tb927.9.11560 | 100.9757 | 107.3599 | 1.9416 | 203.8568 | 116.7710 | 98.7048 | -0.9976 | 0.2682 |
| Tb927.11.10610 | 5.6098 | 134.8241 | 9.7081 | 111.3947 | 89.7198 | 103.3659 | -1.0298 | 0.2668 |
| Tb927.9.13070 | 344.0654 | 77.3990 | 64.0733 | 324.9380 | 213.7045 | 245.9395 | -0.6898 | 0.2664 |
| Tb927.9.8450 | 188.8620 | 212.2231 | 7.7665 | 354.4378 | 204.2366 | 206.7317 | -0.9059 | 0.2659 |
| Tb927.8.5120 | 233.7401 | 49.9348 | 99.0224 | 74.4099 | 84.7604 | 93.7696 | 0.6014 | 0.2654 |
| Tb927.6.1120 | 43.0082 | 289.6221 | 100.9640 | 221.0283 | 240.3048 | 224.2793 | -0.6659 | 0.2648 |
| Tb927.5.3690 | 1.8699 | 122.3404 | 48.5404 | 97.7456 | 150.5850 | 93.7696 | -0.9918 | 0.2642 |
| Tb927.7.3150 | 33.6586 | 2.4967 | 25.2410 | 32.5819 | 25.6986 | 51.2717 | -0.8189 | 0.2642 |
| Tb927.10.13120 | 37.3984 | 14.9805 | 40.7739 | 57.6787 | 39.6751 | 39.7561 | -0.5420 | 0.2641 |
| Tb927.1.1580 | 143.9839 | 117.3469 | 29.1242 | 50.1937 | 47.7905 | 87.1893 | 0.6470 | 0.2633 |
| Tb927.5.3895 | 289.8377 | 134.8241 | 5.8248 | 207.3791 | 297.1123 | 328.7419 | -0.9524 | 0.2620 |
| Tb927.10.10520 | 1.8699 | 7.4902 | 1.9416 | 1.3209 | 0.9017 | 2.1934 | 1.2925 | 0.2615 |
| Tb927.1.40 | 226.2604 | 182.2622 | 56.3069 | 300.7217 | 228.5826 | 161.2179 | -0.5713 | 0.2611 |
| Tb927.11.790 | 35.5285 | 29.9609 | 17.4745 | 30.3804 | 45.0853 | 42.2237 | -0.5066 | 0.2611 |
| Tb927.1.1770 | 132.7644 | 67.4120 | 17.4745 | 91.1411 | 119.4761 | 139.2835 | -0.6838 | 0.2605 |
| Tb927.8.8320 | 246.8295 | 119.8436 | 106.7889 | 340.7886 | 162.3072 | 174.6527 | -0.5152 | 0.2605 |
| Tb927.5.2370 | 57.9675 | 97.3729 | 159.2125 | 171.2749 | 118.5744 | 146.1380 | -0.4709 | 0.2605 |
| Tb927.11.15090 | 542.2770 | 227.2035 | 326.1914 | 460.1087 | 473.3960 | 516.5552 | -0.4023 | 0.2594 |
| Tb927.7.2420 | 20.5691 | 52.4316 | 135.9131 | 111.3947 | 105.0488 | 113.7847 | -0.6593 | 0.2587 |
| Tb927.10.3900 | 443.1712 | 202.2361 | 227.1690 | 208.7000 | 206.9417 | 242.1010 | 0.4096 | 0.2587 |

| | | | | | | | | |
|---|---|---|---|---|---|---|---|---|
| Tb927.4.2080 | 201.9514 | 42.4446 | 11.6497 | 77.4920 | 37.8717 | 16.7250 | 0.9585 | 0.2562 |
| Tb927.4.4220 | 93.4960 | 74.9023 | 17.4745 | 101.2679 | 85.6621 | 95.9630 | -0.6076 | 0.2561 |
| Tb927.5.4350 | 76.6667 | 27.4642 | 3.8832 | 40.5072 | 87.4655 | 69.3675 | -0.8658 | 0.2539 |
| Tb927.4.650 | 306.6670 | 32.4576 | 176.6870 | 128.1260 | 92.8758 | 97.3339 | 0.6993 | 0.2537 |
| Tb927.3.1610 | 41.1383 | 7.4902 | 161.1541 | 98.1859 | 145.6256 | 136.8158 | -0.8552 | 0.2536 |
| Tb927.10.9720 | 102.8456 | 57.4251 | 306.7753 | 306.0053 | 220.9181 | 193.5711 | -0.6227 | 0.2525 |
| Tb927.7.2680 | 54.2277 | 47.4381 | 93.1975 | 66.0443 | 41.0277 | 30.7082 | 0.5062 | 0.2525 |
| Tb927.8.1000 | 9.3496 | 2.4967 | 89.3143 | 82.3352 | 33.8140 | 91.8503 | -1.0344 | 0.2522 |
| Tb927.1.400 | 24.3090 | 9.9870 | 29.1242 | 55.9175 | 20.7393 | 25.2246 | -0.6688 | 0.2522 |
| Tb927.8.7840 | 9.3496 | 4.9935 | 106.7889 | 88.0591 | 86.1130 | 63.0614 | -0.9642 | 0.2518 |
| Tb927.6.2130 | 46.7480 | 7.4902 | 110.6721 | 47.5519 | 160.0529 | 88.2860 | -0.8376 | 0.2517 |
| Tb927.9.7020 | 61.7074 | 202.2361 | 213.5777 | 247.0057 | 215.9587 | 213.3121 | -0.5042 | 0.2517 |
| Tb927.10.8310 | 9.3496 | 59.9218 | 149.5044 | 64.2831 | 162.3072 | 162.5888 | -0.8309 | 0.2516 |
| Tb927.3.2820 | 1.8699 | 9.9870 | 99.0224 | 87.6188 | 80.7027 | 60.5938 | -1.0417 | 0.2510 |
| Tb927.6.2640 | 7.4797 | 19.9739 | 161.1541 | 140.0139 | 105.9505 | 110.7687 | -0.9166 | 0.2509 |
| Tb927.9.10140 | 86.0163 | 706.5780 | 143.6796 | 215.7447 | 172.2260 | 178.2170 | 0.7235 | 0.2500 |
| Tb927.4.2240 | 117.8050 | 62.4186 | 15.5329 | 92.4620 | 114.5167 | 101.4466 | -0.6545 | 0.2488 |
| Tb927.10.15800 | 28.0488 | 44.9414 | 73.7814 | 78.8129 | 53.6515 | 72.6577 | -0.4828 | 0.2488 |
| Tb927.11.14950 | 29.9187 | 14.9805 | 5.8248 | 14.5297 | 24.7969 | 47.4331 | -0.7725 | 0.2486 |
| Tb927.11.7380 | 63.5773 | 59.9218 | 58.2485 | 43.1489 | 24.3461 | 62.5130 | 0.4797 | 0.2479 |
| Tb927.8.4220 | 860.1635 | 4.9935 | 1.9416 | 152.3422 | 67.1771 | 106.9302 | 1.4099 | 0.2474 |
| Tb927.8.6110 | 108.4554 | 7.4902 | 52.4236 | 104.7903 | 101.8929 | 78.1413 | -0.7504 | 0.2472 |
| Tb927.8.7390 | 149.5936 | 214.7198 | 106.7889 | 219.2671 | 256.9864 | 146.9605 | -0.4066 | 0.2468 |
| Tb927.10.2930 | 18.6992 | 7.4902 | 31.0658 | 15.4103 | 11.7222 | 9.0479 | 0.6817 | 0.2464 |
| Tb927.7.6750 | 172.0327 | 9.9870 | 25.2410 | 91.1411 | 151.0359 | 136.5417 | -0.8646 | 0.2463 |
| Tb927.9.6290 | 7.4797 | 2.4967 | 1.9416 | 2.6418 | 7.2137 | 15.9024 | -1.0986 | 0.2449 |
| Tb927.11.15580 | 18.6992 | 2.4967 | 62.1317 | 33.4624 | 43.7328 | 77.3188 | -0.8822 | 0.2449 |
| Tb927.10.5430 | 114.0652 | 29.9609 | 36.8907 | 77.0517 | 96.0318 | 96.7856 | -0.5695 | 0.2449 |
| Tb927.3.2250 | 486.1794 | 641.6627 | 636.8499 | 495.3323 | 476.1011 | 518.2003 | 0.2435 | 0.2445 |
| Tb927.9.9060 | 13.0894 | 27.4642 | 52.4236 | 33.4624 | 64.9229 | 43.3204 | -0.6067 | 0.2436 |
| Tb927.3.2130 | 13.0894 | 84.8892 | 495.1120 | 106.5515 | 87.0147 | 117.8974 | 0.9297 | 0.2436 |
| Tb927.8.3560 | 74.7968 | 84.8892 | 413.5641 | 307.7665 | 293.5055 | 298.5821 | -0.6490 | 0.2436 |
| Tb927.8.3550 | 372.1142 | 1155.9916 | 143.6796 | 302.4829 | 376.0117 | 379.7393 | 0.6585 | 0.2432 |
| Tb927.4.3960 | 78.5367 | 2.4967 | 11.6497 | 13.2089 | 13.0747 | 20.5635 | 0.9917 | 0.2427 |
| Tb927.10.3340 | 132.7644 | 197.2426 | 170.8622 | 228.5133 | 192.9652 | 190.8293 | -0.2930 | 0.2427 |
| Tb927.11.13270 | 104.7156 | 2.4967 | 25.2410 | 93.3426 | 110.0082 | 49.3524 | -0.9243 | 0.2420 |
| Tb927.5.1710 | 1.8699 | 64.9153 | 5.8248 | 15.8506 | 64.4720 | 70.7384 | -1.0733 | 0.2417 |
| Tb927.10.11040 | 196.3417 | 299.6090 | 7.7665 | 279.1473 | 379.6185 | 258.2776 | -0.8658 | 0.2409 |
| Tb927.7.6360 | 3.7398 | 44.9414 | 42.7155 | 63.4025 | 29.7563 | 62.7872 | -0.7790 | 0.2408 |
| Tb927.7.7070 | 59.8375 | 152.3013 | 190.2783 | 195.4911 | 156.8970 | 202.0707 | -0.4643 | 0.2408 |
| Tb927.11.11460 | 80.4066 | 7.4902 | 34.9491 | 111.3947 | 41.0277 | 57.0294 | -0.7601 | 0.2401 |
| Tb927.11.5560 | 9.3496 | 32.4576 | 75.7230 | 17.1715 | 24.7969 | 29.3373 | 0.7203 | 0.2392 |
| Tb927.3.2170 | 46.7480 | 254.6677 | 54.3652 | 225.4312 | 142.0188 | 189.1842 | -0.6517 | 0.2390 |
| Tb927.10.9760 | 179.5124 | 89.8827 | 149.5044 | 95.1038 | 144.7239 | 72.3835 | 0.4290 | 0.2384 |
| Tb927.1.870 | 188.8620 | 64.9153 | 238.8187 | 185.3643 | 229.9352 | 280.4862 | -0.4948 | 0.2384 |
| Tb927.6.4810 | 63.5773 | 12.4837 | 36.8907 | 89.8203 | 43.2819 | 43.5946 | -0.6333 | 0.2382 |
| Tb927.3.3870 | 44.8781 | 32.4576 | 97.0808 | 40.0669 | 51.8481 | 29.8856 | 0.5258 | 0.2368 |
| Tb927.9.9310 | 910.6513 | 511.8321 | 805.7705 | 851.9715 | 890.4353 | 1013.9178 | -0.3057 | 0.2365 |
| Tb927.4.2590 | 136.5042 | 117.3469 | 25.2410 | 74.8502 | 51.3973 | 58.4003 | 0.5947 | 0.2365 |
| Tb927.5.4420 | 14.9594 | 37.4511 | 172.8038 | 47.5519 | 48.2413 | 36.7401 | 0.7676 | 0.2349 |
| Tb927.9.11750 | 1.8699 | 114.8501 | 135.9131 | 243.0430 | 147.4290 | 94.3179 | -0.9417 | 0.2346 |
| Tb927.3.1890 | 93.4960 | 17.4772 | 165.0373 | 33.0222 | 61.7669 | 75.1253 | 0.7033 | 0.2346 |
| Tb927.3.5655 | 1.8699 | 27.4642 | 5.8248 | 21.5745 | 26.6003 | 14.8057 | -0.8757 | 0.2346 |
| Tb927.3.4770 | 110.3253 | 72.4055 | 190.2783 | 109.1933 | 87.0147 | 81.9798 | 0.4277 | 0.2346 |
| Tb927.10.10390 | 265.5287 | 322.0797 | 157.2709 | 375.5719 | 287.6444 | 287.3407 | -0.3538 | 0.2346 |
| Tb927.7.4290 | 269.2686 | 47.4381 | 1139.7284 | 309.9679 | 233.9929 | 284.0505 | 0.8153 | 0.2346 |
| Tb927.5.910 | 41.1383 | 24.9674 | 25.2410 | 35.2236 | 59.9635 | 33.1758 | -0.4820 | 0.2344 |
| Tb927.7.4100 | 155.2034 | 1455.6006 | 17.4745 | 221.0283 | 287.1936 | 302.6948 | 1.0049 | 0.2343 |
| Tb927.8.7000 | 35.5285 | 47.4381 | 1.9416 | 33.9027 | 51.8481 | 62.7872 | -0.8153 | 0.2343 |
| Tb927.11.14480 | 170.1628 | 64.9153 | 165.0373 | 158.9466 | 165.4632 | 214.9571 | -0.4262 | 0.2325 |
| Tb927.10.6320 | 63.5773 | 54.9283 | 64.0733 | 70.8876 | 89.2690 | 69.0934 | -0.3240 | 0.2319 |
| Tb927.10.11160 | 205.6913 | 67.4120 | 1170.7942 | 346.0722 | 259.2407 | 227.5694 | 0.7945 | 0.2316 |
| Tb927.10.2370 | 540.4071 | 304.6025 | 324.2498 | 495.7726 | 454.9110 | 505.0396 | -0.3146 | 0.2316 |
| Tb927.11.11620 | 35.5285 | 124.8371 | 93.1975 | 144.4169 | 122.1813 | 88.8343 | -0.4927 | 0.2308 |
| Tb927.8.2350 | 29.9187 | 264.6547 | 34.9491 | 146.6184 | 221.3690 | 182.6039 | -0.7463 | 0.2304 |
| Tb927.10.5440 | 173.9026 | 67.4120 | 48.5404 | 138.2527 | 169.9717 | 107.4786 | -0.5162 | 0.2304 |
| Tb927.3.5350 | 194.4717 | 72.4055 | 133.9715 | 155.8646 | 200.1789 | 176.8461 | -0.4055 | 0.2297 |
| Tb927.6.1740 | 7.4797 | 77.3990 | 1.9416 | 49.7534 | 68.0789 | 49.3524 | -0.9602 | 0.2292 |
| Tb927.10.1300 | 18.6992 | 37.4511 | 89.3143 | 31.7013 | 34.7157 | 30.9823 | 0.5810 | 0.2290 |
| Tb927.7.1470 | 80.4066 | 12.4837 | 5.8248 | 85.4173 | 42.8311 | 47.9815 | -0.8279 | 0.2288 |
| Tb927.11.5060 | 215.0409 | 39.9479 | 91.2559 | 215.3044 | 198.3755 | 107.7528 | -0.5859 | 0.2287 |
| Tb927.2.4990 | 205.6913 | 2.4967 | 13.5913 | 42.7087 | 42.8311 | 20.5635 | 1.0676 | 0.2282 |
| Tb927.9.13280 | 108.4554 | 179.7654 | 89.3143 | 205.6179 | 158.7004 | 126.6712 | -0.3837 | 0.2281 |
| Tb927.1.1030 | 41.1383 | 62.4186 | 69.8982 | 67.3652 | 73.4891 | 79.5122 | -0.3495 | 0.2272 |
| Tb927.8.2740 | 143.9839 | 89.8827 | 13.5913 | 188.0061 | 77.9976 | 134.6224 | -0.6951 | 0.2271 |

| | | | | | | | | |
|---|---|---|---|---|---|---|---|---|
| Tb927.11.3930 | 24.3090 | 79.8957 | 17.4745 | 60.7608 | 67.1771 | 52.3684 | -0.5830 | 0.2268 |
| Tb927.9.9970 | 160.8132 | 29.9609 | 34.9491 | 112.2753 | 73.4891 | 171.6367 | -0.6586 | 0.2263 |
| Tb927.9.4200 | 209.4311 | 107.3599 | 108.7305 | 174.7973 | 158.2495 | 217.9731 | -0.3700 | 0.2252 |
| Tb927.11.7960 | 1.8699 | 62.4186 | 137.8547 | 25.0968 | 16.6816 | 61.1421 | 0.9719 | 0.2252 |
| Tb927.1.3850 | 506.7485 | 1141.0111 | 594.1344 | 1016.2017 | 899.0015 | 958.8076 | -0.3597 | 0.2251 |
| Tb927.1.2230 | 9.3496 | 67.4120 | 93.1975 | 82.7755 | 132.1000 | 58.4003 | -0.6870 | 0.2243 |
| Tb927.8.2940 | 11.2195 | 22.4707 | 33.0075 | 26.4177 | 22.0918 | 50.9975 | -0.5829 | 0.2231 |
| Tb927.2.3275 | 11.2195 | 9.9870 | 3.8832 | 7.4850 | 4.0577 | 0.2742 | 1.0974 | 0.2231 |
| Tb927.3.2840 | 78.5367 | 137.3208 | 81.5479 | 125.4842 | 46.4379 | 26.8696 | 0.5802 | 0.2229 |
| Tb927.10.6200 | 117.8050 | 27.4642 | 81.5479 | 106.9918 | 92.8758 | 121.7359 | -0.4962 | 0.2225 |
| Tb927.10.12200 | 1200.4890 | 494.3549 | 679.5655 | 1036.8956 | 972.9415 | 1040.7874 | -0.3606 | 0.2218 |
| Tb927.7.2105 | 228.1303 | 129.8306 | 75.7230 | 109.1933 | 256.0847 | 245.3911 | -0.4929 | 0.2209 |
| Tb927.11.10530 | 86.0163 | 29.9609 | 23.2994 | 103.0291 | 61.3161 | 44.4172 | -0.5767 | 0.2200 |
| Tb927.6.2850 | 86.0163 | 2.4967 | 15.5329 | 18.0521 | 27.9529 | 8.7738 | 0.9356 | 0.2194 |
| Tb927.6.4070 | 114.0652 | 24.9674 | 95.1392 | 64.2831 | 141.1171 | 140.9285 | -0.5587 | 0.2188 |
| Tb927.7.6350 | 86.0163 | 34.9544 | 52.4236 | 71.3278 | 112.7133 | 55.6585 | -0.4583 | 0.2177 |
| Tb927.10.11830 | 7.4797 | 22.4707 | 3.8832 | 17.6118 | 26.6003 | 10.9672 | -0.7351 | 0.2176 |
| Tb927.10.15470 | 181.3823 | 179.7654 | 227.1690 | 261.0952 | 239.4031 | 202.0707 | -0.2543 | 0.2176 |
| Tb927.7.6400 | 57.9675 | 282.1319 | 11.6497 | 32.5819 | 91.0724 | 73.4802 | 0.8314 | 0.2170 |
| Tb927.3.3760 | 72.9269 | 27.4642 | 7.7665 | 49.7534 | 64.4720 | 56.4811 | -0.6535 | 0.2169 |
| Tb927.7.2570 | 699.3503 | 12.4837 | 54.3652 | 134.7304 | 134.3543 | 131.0581 | 0.9383 | 0.2168 |
| Tb927.3.1410 | 43.0082 | 97.3729 | 25.2410 | 33.0222 | 131.1983 | 87.7376 | -0.6131 | 0.2165 |
| Tb927.11.7530 | 3.7398 | 54.9283 | 81.5479 | 89.8203 | 76.1942 | 67.1741 | -0.7360 | 0.2156 |
| Tb927.3.3300 | 186.9921 | 302.1058 | 97.0808 | 161.1481 | 146.5273 | 131.0581 | 0.4149 | 0.2156 |
| Tb927.10.8350 | 280.4881 | 42.4446 | 89.3143 | 111.8350 | 82.5062 | 79.7864 | 0.5924 | 0.2156 |
| Tb927.5.2570 | 1.8699 | 2.4967 | 100.9640 | 81.8949 | 68.5297 | 66.8999 | -1.0405 | 0.2151 |
| Tb927.9.14120 | 117.8050 | 24.9674 | 1.9416 | 74.8502 | 102.7946 | 88.2860 | -0.8741 | 0.2146 |
| Tb927.4.2740 | 31.7887 | 7.4902 | 128.1466 | 30.8207 | 136.1577 | 128.0421 | -0.8131 | 0.2136 |
| Tb927.1.2780 | 71.0570 | 32.4576 | 25.2410 | 44.4698 | 28.4038 | 14.2574 | 0.5714 | 0.2113 |
| Tb927.9.7540 | 1.8699 | 19.9739 | 126.2050 | 82.3352 | 128.0423 | 67.4483 | -0.9055 | 0.2110 |
| Tb927.1.1960 | 57.9675 | 72.4055 | 66.0149 | 45.7907 | 26.1495 | 72.3835 | 0.4388 | 0.2110 |
| Tb927.6.4510 | 181.3823 | 112.3534 | 27.1826 | 158.0660 | 93.7775 | 231.4079 | -0.5909 | 0.2091 |
| Tb927.11.11910 | 48.6179 | 2.4967 | 42.7155 | 42.2684 | 58.6109 | 52.9167 | -0.7007 | 0.2089 |
| Tb927.6.1850 | 153.3335 | 67.4120 | 91.2559 | 149.2601 | 126.2389 | 125.8486 | -0.3572 | 0.2089 |
| Tb927.4.1880 | 3.7398 | 62.4186 | 1.9416 | 46.2310 | 41.4785 | 40.3045 | -0.9292 | 0.2088 |
| Tb927.8.2410 | 18.6992 | 69.9088 | 23.2994 | 28.1789 | 68.5297 | 69.0934 | -0.5822 | 0.2086 |
| Tb927.9.4960 | 7.4797 | 19.9739 | 21.3578 | 24.2162 | 39.2242 | 11.7897 | -0.6286 | 0.2084 |
| Tb927.8.2570 | 3.7398 | 72.4055 | 95.1392 | 58.5593 | 68.5297 | 167.5240 | -0.7853 | 0.2082 |
| Tb927.11.16980 | 400.1630 | 526.8126 | 1011.5817 | 829.9568 | 786.7391 | 869.4249 | -0.3586 | 0.2073 |
| Tb927.5.1700 | 3.7398 | 137.3208 | 79.6062 | 127.6857 | 100.5403 | 146.1380 | -0.7672 | 0.2068 |
| Tb927.10.5590 | 115.9351 | 162.2882 | 77.6646 | 160.2675 | 129.8458 | 154.6375 | -0.3272 | 0.2038 |
| Tb927.11.10080 | 162.6831 | 99.8697 | 1.9416 | 54.1563 | 40.5768 | 51.8200 | 0.8516 | 0.2036 |
| Tb927.6.3760 | 41.1383 | 37.4511 | 343.6660 | 261.5354 | 216.8605 | 202.6190 | -0.6877 | 0.2028 |
| Tb927.5.860 | 1.8699 | 7.4902 | 19.4162 | 0.4403 | 33.3631 | 28.2405 | -1.1075 | 0.2026 |
| Tb927.9.5350 | 1.8699 | 2.4967 | 120.3802 | 7.0447 | 16.6816 | 33.9983 | 1.1129 | 0.2016 |
| Tb927.2.4090 | 142.1140 | 87.3860 | 100.9640 | 139.5736 | 117.6727 | 147.7830 | -0.2894 | 0.2009 |
| Tb927.11.890 | 16.8293 | 137.3208 | 116.4969 | 132.0886 | 137.0594 | 131.8806 | -0.5713 | 0.2009 |
| Tb927.8.4680 | 347.8052 | 64.9153 | 116.4969 | 323.1768 | 222.7215 | 216.8764 | -0.5243 | 0.2009 |
| Tb927.10.5570 | 119.6749 | 34.9544 | 3.8832 | 87.1785 | 105.9505 | 75.3995 | -0.7572 | 0.2003 |
| Tb927.10.10460 | 3.7398 | 4.9935 | 5.8248 | 2.6418 | 0.4509 | 4.1127 | 0.9922 | 0.1995 |
| Tb927.6.4130 | 48.6179 | 9.9870 | 112.6137 | 107.4321 | 64.9229 | 92.6729 | -0.6238 | 0.1993 |
| Tb927.10.11200 | 24.3090 | 9.9870 | 34.9491 | 21.5745 | 45.9870 | 33.1758 | -0.5257 | 0.1988 |
| Tb927.5.660 | 301.0572 | 724.0552 | 399.9728 | 619.0553 | 591.9704 | 583.7293 | -0.3347 | 0.1981 |
| Tb927.10.13750 | 1.8699 | 57.4251 | 77.6646 | 51.5146 | 83.8587 | 97.6081 | -0.7694 | 0.1980 |
| Tb927.1.1240 | 119.6749 | 27.4642 | 50.4820 | 145.2975 | 65.8246 | 74.8511 | -0.5260 | 0.1968 |
| Tb927.10.9960 | 226.2604 | 114.8501 | 227.1690 | 232.0357 | 235.7963 | 236.0690 | -0.3046 | 0.1968 |
| Tb927.4.890 | 129.0245 | 234.6938 | 44.6572 | 111.3947 | 100.0894 | 78.1413 | 0.4922 | 0.1950 |
| Tb927.7.3520 | 29.9187 | 37.4511 | 64.0733 | 75.7308 | 33.3631 | 70.1901 | -0.4468 | 0.1949 |
| Tb927.11.8780 | 140.2440 | 199.7394 | 172.8038 | 206.4985 | 204.2366 | 190.8293 | -0.2336 | 0.1947 |
| Tb927.11.13460 | 82.2765 | 59.9218 | 23.2994 | 69.1264 | 74.8417 | 78.6897 | -0.4286 | 0.1944 |
| Tb927.8.4700 | 7.4797 | 4.9935 | 1.9416 | 7.4850 | 8.5662 | 7.9512 | -0.7332 | 0.1940 |
| Tb927.10.480 | 1.8699 | 2.4967 | 3.8832 | 2.6418 | 0.9017 | 14.2574 | -1.1205 | 0.1929 |
| Tb927.10.2520 | 91.6261 | 37.4511 | 93.1975 | 83.2158 | 128.9441 | 81.7057 | -0.3945 | 0.1926 |
| Tb927.3.5380 | 278.6182 | 144.8110 | 34.9491 | 251.8489 | 158.2495 | 261.8419 | -0.5513 | 0.1924 |
| Tb927.1.2600 | 308.5369 | 54.9283 | 29.1242 | 157.1854 | 237.5997 | 220.1666 | -0.6450 | 0.1923 |
| Tb927.6.4040 | 362.7646 | 147.3078 | 73.7814 | 164.2302 | 131.1983 | 123.6552 | 0.4800 | 0.1919 |
| Tb927.11.11770 | 33.6586 | 97.3729 | 77.6646 | 80.1338 | 88.8181 | 102.5433 | -0.3876 | 0.1917 |
| Tb927.11.13150 | 3.7398 | 921.2978 | 48.5404 | 150.5810 | 160.5038 | 178.4912 | 0.9906 | 0.1917 |
| Tb927.5.320 | 1.8699 | 9.9870 | 15.5329 | 11.0074 | 23.4444 | 10.4188 | -0.7161 | 0.1916 |
| Tb927.10.4440 | 127.1546 | 162.2882 | 77.6646 | 115.7977 | 90.1707 | 86.3667 | 0.3250 | 0.1915 |
| Tb927.10.7960 | 3.7398 | 42.4446 | 122.3218 | 89.8203 | 95.5809 | 92.9470 | -0.7234 | 0.1910 |
| Tb927.1.1380 | 155.2034 | 24.9674 | 275.7094 | 217.9462 | 187.5550 | 277.1960 | -0.5799 | 0.1902 |
| Tb927.5.3100 | 7.4797 | 82.3925 | 31.0658 | 49.7534 | 64.0212 | 69.3675 | -0.6120 | 0.1902 |
| Tb927.11.5580 | 134.6343 | 242.1840 | 77.6646 | 204.2970 | 222.2707 | 165.3306 | -0.3855 | 0.1900 |
| Tb927.11.9890 | 415.1224 | 259.6612 | 869.8438 | 316.5724 | 463.9281 | 389.6098 | 0.4016 | 0.1900 |

| | | | | | | | | |
|---|---|---|---|---|---|---|---|---|
| Tb927.8.3370 | 86.0163 | 179.7654 | 44.6572 | 135.6110 | 154.1918 | 126.9454 | -0.4313 | 0.1876 |
| Tb927.10.7110 | 869.5131 | 1185.9525 | 324.2498 | 540.6827 | 518.0305 | 738.9152 | 0.4039 | 0.1869 |
| Tb927.4.2260 | 130.8944 | 19.9739 | 87.3727 | 77.0517 | 27.9529 | 56.4811 | 0.5662 | 0.1866 |
| Tb927.11.1560 | 222.5206 | 24.9674 | 97.0808 | 217.9462 | 161.8563 | 128.5904 | -0.5567 | 0.1862 |
| Tb927.10.7170 | 54.2277 | 24.9674 | 79.6062 | 75.2905 | 39.2242 | 107.2044 | -0.4759 | 0.1862 |
| Tb927.5.3830 | 478.6997 | 199.7394 | 97.0808 | 169.9540 | 250.2236 | 135.1708 | 0.4831 | 0.1862 |
| Tb927.4.960 | 69.1871 | 42.4446 | 97.0808 | 59.8802 | 45.5362 | 58.9487 | 0.3511 | 0.1861 |
| Tb927.11.9070 | 13.0894 | 49.9348 | 89.3143 | 3.9627 | 26.1495 | 59.2229 | 0.7666 | 0.1853 |
| Tb927.6.3230 | 254.3092 | 17.4772 | 182.5119 | 120.2006 | 59.5126 | 114.0589 | 0.6314 | 0.1852 |
| Tb927.9.9150 | 1.8699 | 202.2361 | 46.5988 | 118.8797 | 168.6191 | 154.0892 | -0.8213 | 0.1844 |
| Tb927.9.15070 | 334.7158 | 57.4251 | 287.3591 | 370.7287 | 298.9158 | 280.7604 | -0.4814 | 0.1842 |
| Tb927.10.8880 | 3.7398 | 2.4967 | 13.5913 | 0.4403 | 1.3526 | 7.6770 | 1.0559 | 0.1839 |
| Tb927.6.2630 | 80.4066 | 89.8827 | 77.6646 | 145.2975 | 72.1365 | 92.6729 | -0.3239 | 0.1838 |
| Tb927.11.6220 | 110.3253 | 798.9575 | 71.8398 | 209.1403 | 231.7386 | 186.9908 | 0.6421 | 0.1838 |
| Tb927.3.4750 | 437.5614 | 137.3208 | 217.4609 | 347.8333 | 334.5332 | 344.6443 | -0.3717 | 0.1837 |
| Tb927.11.13560 | 95.3660 | 24.9674 | 170.8622 | 151.0213 | 107.7539 | 155.4601 | -0.5038 | 0.1834 |
| Tb927.11.15770 | 86.0163 | 39.9479 | 56.3069 | 92.0217 | 62.6686 | 77.8671 | -0.3432 | 0.1827 |
| Tb927.2.2670 | 54.2277 | 34.9544 | 60.1901 | 88.9397 | 59.9635 | 44.9655 | -0.3674 | 0.1827 |
| Tb927.8.2230 | 243.0897 | 27.4642 | 25.2410 | 179.2002 | 134.8051 | 151.3474 | -0.6502 | 0.1825 |
| Tb927.8.1270 | 69.1871 | 19.9739 | 40.7739 | 58.9996 | 55.0041 | 60.0454 | -0.4092 | 0.1825 |
| Tb927.9.2840 | 1.8699 | 4.9935 | 1.9416 | 4.8432 | 5.4102 | 4.9352 | -0.8328 | 0.1817 |
| Tb927.5.3940 | 157.0733 | 214.7198 | 9.7081 | 187.5658 | 188.4567 | 219.0698 | -0.6435 | 0.1815 |
| Tb927.11.2260 | 123.4148 | 7.4902 | 56.3069 | 87.6188 | 111.8116 | 88.0118 | -0.6116 | 0.1815 |
| Tb927.7.1540 | 7.4797 | 2.4967 | 161.1541 | 136.9319 | 82.0553 | 96.7856 | -0.8807 | 0.1815 |
| Tb927.7.5300 | 71.0570 | 4.9935 | 87.3727 | 81.4546 | 81.1536 | 88.5602 | -0.6129 | 0.1808 |
| Tb927.10.680 | 443.1712 | 394.4852 | 679.5655 | 394.9449 | 372.4049 | 497.6368 | 0.2629 | 0.1808 |
| Tb927.4.2430 | 48.6179 | 19.9739 | 42.7155 | 0.4403 | 35.1666 | 26.3213 | 0.8481 | 0.1799 |
| Tb927.6.2380 | 67.3171 | 67.4120 | 7.7665 | 37.8654 | 79.8010 | 96.7856 | -0.5938 | 0.1798 |
| Tb927.5.470 | 11.2195 | 22.4707 | 9.7081 | 15.4103 | 33.8140 | 13.4348 | -0.5455 | 0.1798 |
| Tb927.7.5010 | 26.1789 | 4.9935 | 9.7081 | 23.3357 | 19.8375 | 18.0959 | -0.5586 | 0.1792 |
| Tb927.7.7340 | 91.6261 | 4.9935 | 1.9416 | 41.8281 | 33.8140 | 107.2044 | -0.8859 | 0.1786 |
| Tb927.1.2580 | 5.6098 | 204.7328 | 11.6497 | 146.1781 | 154.6427 | 88.8343 | -0.8176 | 0.1786 |
| Tb927.10.10890 | 11.2195 | 24.9674 | 3.8832 | 23.7759 | 15.3290 | 19.4668 | -0.5759 | 0.1760 |
| Tb927.10.11880 | 69.1871 | 77.3990 | 11.6497 | 91.1411 | 63.5703 | 69.3675 | -0.5065 | 0.1754 |
| Tb927.7.5830 | 87.8863 | 2.4967 | 31.0658 | 33.9027 | 67.6280 | 98.7048 | -0.7141 | 0.1754 |
| Tb927.10.610 | 119.6749 | 42.4446 | 1.9416 | 5.7238 | 44.6345 | 40.3045 | 0.8565 | 0.1754 |
| Tb927.11.6310 | 211.3010 | 14.9805 | 9.7081 | 127.2454 | 112.2625 | 156.8310 | -0.7445 | 0.1753 |
| Tb927.4.3580 | 7.4797 | 2.4967 | 21.3578 | 23.7759 | 18.9358 | 8.2254 | -0.6773 | 0.1753 |
| Tb927.9.1470 | 13.0894 | 39.9479 | 7.7665 | 21.5745 | 3.6068 | 12.0639 | 0.6913 | 0.1753 |
| Tb927.9.14230 | 50.4879 | 57.4251 | 1.9416 | 48.4325 | 6.7628 | 3.0160 | 0.9160 | 0.1753 |
| Tb927.11.16490 | 89.7562 | 52.4316 | 122.3218 | 129.8871 | 135.2560 | 74.8511 | -0.3557 | 0.1751 |
| Tb927.11.10520 | 3.7398 | 29.9609 | 1.9416 | 7.0447 | 0.9017 | 10.1447 | 0.9490 | 0.1750 |
| Tb927.8.7280 | 273.0084 | 187.2557 | 33.0075 | 296.7591 | 209.1959 | 196.3129 | -0.5097 | 0.1741 |
| Tb927.9.6710 | 301.0572 | 109.8567 | 415.5057 | 370.2884 | 361.1335 | 343.2734 | -0.3766 | 0.1737 |
| Tb927.9.14080 | 508.6184 | 526.8126 | 827.1282 | 625.2194 | 817.8479 | 762.7689 | -0.2436 | 0.1727 |
| Tb927.11.12440 | 185.1221 | 816.4347 | 192.2199 | 301.6023 | 238.9523 | 322.7099 | 0.4656 | 0.1723 |
| Tb927.10.10900 | 14.9594 | 24.9674 | 1.9416 | 21.5745 | 21.1901 | 20.0151 | -0.6050 | 0.1722 |
| Tb927.11.11210 | 44.8781 | 19.9739 | 172.8038 | 90.7008 | 110.0082 | 148.0572 | -0.5495 | 0.1718 |
| Tb927.10.10160 | 104.7156 | 74.9023 | 97.0808 | 106.5515 | 108.6557 | 110.7687 | -0.2311 | 0.1718 |
| Tb927.10.13670 | 254.3092 | 127.3338 | 50.4820 | 268.1399 | 160.5038 | 160.6695 | -0.4463 | 0.1699 |
| Tb927.8.3990 | 43.0082 | 97.3729 | 83.4895 | 73.9696 | 88.3673 | 118.7200 | -0.3354 | 0.1697 |
| Tb927.7.7390 | 52.3578 | 2.4967 | 108.7305 | 44.0295 | 137.9611 | 85.2700 | -0.7031 | 0.1695 |
| Tb927.3.5170 | 106.5855 | 102.3664 | 232.9939 | 202.9762 | 173.1277 | 176.2978 | -0.3192 | 0.1688 |
| Tb927.8.5510 | 44.8781 | 39.9479 | 1.9416 | 62.0816 | 25.2478 | 49.3524 | -0.6593 | 0.1685 |
| Tb927.8.6380 | 316.0166 | 57.4251 | 21.3578 | 64.2831 | 117.2219 | 74.0286 | 0.6299 | 0.1681 |
| Tb927.9.8180 | 143.9839 | 2.4967 | 62.1317 | 131.6483 | 87.9164 | 117.6232 | -0.6880 | 0.1677 |
| Tb927.7.5760 | 9.3496 | 4.9935 | 87.3727 | 37.4251 | 76.1942 | 52.3684 | -0.7001 | 0.1670 |
| Tb927.11.13120 | 241.2198 | 297.1123 | 5.8248 | 242.6027 | 330.0246 | 301.8722 | -0.6855 | 0.1663 |
| Tb927.1.3040 | 5.6098 | 32.4576 | 62.1317 | 46.2310 | 84.3096 | 23.0311 | -0.6156 | 0.1663 |
| Tb927.10.9870 | 158.9433 | 92.3795 | 40.7739 | 100.8276 | 137.0594 | 146.1380 | -0.3938 | 0.1663 |
| Tb927.10.12750 | 316.0166 | 581.7409 | 739.7555 | 674.0922 | 700.1752 | 616.3567 | -0.2820 | 0.1657 |
| Tb927.10.10510 | 1.8699 | 4.9935 | 3.8832 | 2.6418 | 1.3526 | 1.9193 | 0.8398 | 0.1647 |
| Tb927.7.3300 | 590.8949 | 139.8176 | 300.9504 | 401.9897 | 482.8639 | 463.6384 | -0.3845 | 0.1647 |
| Tb927.10.5980 | 39.2683 | 67.4120 | 97.0808 | 79.6935 | 93.3266 | 81.1573 | -0.3196 | 0.1645 |
| Tb927.11.13130 | 78.5367 | 174.7719 | 225.2274 | 211.3418 | 193.4161 | 193.2969 | -0.3229 | 0.1633 |
| Tb927.7.3970 | 112.1952 | 424.4462 | 260.1765 | 369.8481 | 310.1871 | 342.4509 | -0.3624 | 0.1632 |
| Tb927.9.10250 | 56.0976 | 134.8241 | 388.3231 | 140.0139 | 117.2219 | 159.2986 | 0.4762 | 0.1629 |
| Tb927.10.12710 | 5.6098 | 2.4967 | 36.8907 | 26.4177 | 38.7734 | 9.8705 | -0.7239 | 0.1622 |
| Tb927.7.3140 | 7.4797 | 4.9935 | 1.9416 | 8.8059 | 7.2137 | 6.5803 | -0.6444 | 0.1602 |
| Tb927.9.10850 | 76.6667 | 12.4837 | 46.5988 | 102.1485 | 55.0041 | 36.7401 | -0.5041 | 0.1602 |
| Tb927.1.2570 | 134.6343 | 4.9935 | 124.2634 | 101.2679 | 193.8669 | 112.1396 | -0.6219 | 0.1602 |
| Tb927.4.5220 | 95.3660 | 57.4251 | 766.9382 | 487.4070 | 485.5690 | 421.1405 | -0.5992 | 0.1602 |
| Tb927.10.16160 | 117.8050 | 32.4576 | 19.4162 | 80.5741 | 70.7840 | 86.0925 | -0.4794 | 0.1590 |
| Tb927.7.760 | 3.7398 | 47.4381 | 145.6212 | 69.5667 | 113.1642 | 127.4937 | -0.6561 | 0.1589 |
| Tb927.11.2140 | 33.6586 | 32.4576 | 1.9416 | 16.7312 | 48.2413 | 40.0303 | -0.6311 | 0.1589 |

| | | | | | | | | |
|---|---|---|---|---|---|---|---|---|
| Tb927.9.10160 | 33.6586 | 99.8697 | 114.5553 | 62.5219 | 66.2754 | 63.3356 | 0.3654 | 0.1589 |
| Tb927.3.4590 | 158.9433 | 339.5569 | 60.1901 | 103.4694 | 120.3778 | 186.1682 | 0.4427 | 0.1589 |
| Tb927.11.8400 | 3.7398 | 74.9023 | 165.0373 | 38.3057 | 65.8246 | 49.3524 | 0.6668 | 0.1589 |
| Tb927.3.4830 | 188.8620 | 157.2947 | 147.5628 | 161.5884 | 100.0894 | 155.7343 | 0.2424 | 0.1580 |
| Tb927.11.10410 | 13.0894 | 184.7589 | 69.8982 | 112.7156 | 155.0935 | 120.9134 | -0.5436 | 0.1578 |
| Tb927.9.2470 | 54.2277 | 62.4186 | 44.6572 | 36.9848 | 87.9164 | 78.4155 | -0.3378 | 0.1557 |
| Tb927.11.3110 | 269.2686 | 212.2231 | 388.3231 | 201.2150 | 289.4478 | 242.1010 | 0.2492 | 0.1557 |
| Tb927.10.12000 | 22.4390 | 64.9153 | 1.9416 | 37.8654 | 6.7628 | 7.4029 | 0.7725 | 0.1557 |
| Tb927.5.550 | 979.8384 | 544.2898 | 137.8547 | 282.6696 | 449.0499 | 485.5728 | 0.4493 | 0.1550 |
| Tb927.2.3440 | 230.0002 | 117.3469 | 120.3802 | 170.8346 | 121.2795 | 83.3507 | 0.3204 | 0.1548 |
| Tb927.4.1190 | 114.0652 | 177.2687 | 151.4460 | 136.9319 | 145.6256 | 87.1893 | 0.2587 | 0.1528 |
| Tb927.11.12360 | 3.7398 | 29.9609 | 1.9416 | 2.6418 | 13.0747 | 4.3869 | 0.8041 | 0.1520 |
| Tb927.6.2040 | 1.8699 | 64.9153 | 143.6796 | 224.9909 | 41.0277 | 83.3507 | -0.7312 | 0.1519 |
| Tb927.7.4370 | 151.4636 | 12.4837 | 15.5329 | 50.1937 | 121.2795 | 105.8335 | -0.6226 | 0.1519 |
| Tb927.11.5870 | 18.6992 | 114.8501 | 60.1901 | 102.1485 | 67.6280 | 90.7536 | -0.4361 | 0.1519 |
| Tb927.3.3560 | 1.8699 | 17.4772 | 141.7379 | 65.6040 | 63.5703 | 139.8318 | -0.7380 | 0.1512 |
| Tb927.11.11590 | 24.3090 | 536.7995 | 266.0013 | 470.6757 | 397.2018 | 348.4828 | -0.5579 | 0.1506 |
| Tb927.10.8130 | 14.9594 | 12.4837 | 3.8832 | 23.7759 | 5.8611 | 16.9992 | -0.5793 | 0.1504 |
| Tb927.5.4130 | 9.3496 | 144.8110 | 174.7454 | 131.2080 | 46.4379 | 37.5627 | 0.6113 | 0.1499 |
| Tb927.4.550 | 123.4148 | 12.4837 | 17.4745 | 115.3574 | 44.6345 | 70.7384 | -0.5827 | 0.1498 |
| Tb927.6.2540 | 11.2195 | 152.3013 | 110.6721 | 106.5515 | 131.6492 | 152.7183 | -0.5158 | 0.1498 |
| Tb927.4.880 | 652.6023 | 164.7850 | 81.5479 | 466.2728 | 431.4666 | 350.6763 | -0.4727 | 0.1494 |
| Tb927.11.10440 | 1.8699 | 47.4381 | 95.1392 | 44.9101 | 82.0553 | 98.4306 | -0.6430 | 0.1490 |
| Tb927.1.1500 | 295.4475 | 159.7915 | 139.7963 | 132.9692 | 203.7857 | 152.7183 | 0.2839 | 0.1490 |
| Tb927.11.5420 | 91.6261 | 2.4967 | 106.7889 | 38.3057 | 33.3631 | 58.6745 | 0.6280 | 0.1486 |
| Tb927.7.5640 | 162.6831 | 92.3795 | 42.7155 | 134.7304 | 102.7946 | 143.9445 | -0.3562 | 0.1483 |
| Tb927.8.7580 | 5.6098 | 184.7589 | 110.6721 | 96.8650 | 44.1836 | 55.1102 | 0.6151 | 0.1482 |
| Tb927.11.11320 | 14.9594 | 177.2687 | 310.6585 | 302.9232 | 217.3113 | 214.4088 | -0.5472 | 0.1479 |
| Tb927.3.5220 | 54.2277 | 22.4707 | 149.5044 | 82.7755 | 98.2860 | 127.7679 | -0.4445 | 0.1477 |
| Tb927.4.3880 | 145.8538 | 254.6677 | 266.0013 | 339.9080 | 214.6062 | 241.5526 | -0.2576 | 0.1477 |
| Tb927.10.3580 | 16.8293 | 112.3534 | 83.4895 | 51.9549 | 64.9229 | 38.3852 | 0.4493 | 0.1473 |
| Tb927.4.5300 | 13.0894 | 17.4772 | 1.9416 | 7.0447 | 9.9188 | 4.1127 | 0.6162 | 0.1470 |
| Tb927.4.2130 | 127.1546 | 17.4772 | 13.5913 | 79.6935 | 83.4079 | 68.8192 | -0.5452 | 0.1470 |
| Tb927.4.3410 | 37.3984 | 7.4902 | 95.1392 | 30.8207 | 47.7905 | 17.2733 | 0.5546 | 0.1458 |
| Tb927.3.5360 | 123.4148 | 82.3925 | 95.1392 | 106.9918 | 95.1301 | 36.7401 | 0.3376 | 0.1455 |
| Tb927.8.3790 | 14.9594 | 2.4967 | 42.7155 | 28.6192 | 0.9017 | 4.3869 | 0.8367 | 0.1447 |
| Tb927.7.2230 | 1.8699 | 22.4707 | 7.7665 | 11.0074 | 13.5256 | 22.7569 | -0.5957 | 0.1445 |
| Tb927.9.12430 | 16.8293 | 117.3469 | 19.4162 | 49.7534 | 42.3802 | 8.4996 | 0.6037 | 0.1441 |
| Tb927.4.1850 | 13.0894 | 29.9609 | 73.7814 | 52.8354 | 54.1024 | 49.9008 | -0.4225 | 0.1434 |
| Tb927.7.1700 | 158.9433 | 79.8957 | 85.4311 | 118.8797 | 167.2666 | 108.8495 | -0.2798 | 0.1433 |
| Tb927.10.7280 | 3.7398 | 32.4576 | 29.1242 | 21.1342 | 57.7092 | 16.9992 | -0.5607 | 0.1433 |
| Tb927.10.7060 | 41.1383 | 49.9348 | 66.0149 | 112.7156 | 70.7840 | 24.9504 | -0.4059 | 0.1433 |
| Tb927.10.10515 | 5.6098 | 4.9935 | 1.9416 | 1.3209 | 2.2543 | 3.8385 | 0.7358 | 0.1433 |
| Tb927.10.12700 | 781.6268 | 304.6025 | 378.6150 | 407.2732 | 429.2124 | 369.8689 | 0.2815 | 0.1430 |
| Tb927.11.11700 | 26.1789 | 282.1319 | 104.8472 | 48.8728 | 153.7410 | 85.2700 | 0.5179 | 0.1423 |
| Tb927.10.5510 | 104.7156 | 57.4251 | 1112.5457 | 275.6249 | 283.5867 | 285.6956 | 0.5938 | 0.1412 |
| Tb927.11.960 | 445.0411 | 179.7654 | 141.7379 | 314.3709 | 279.9799 | 364.1111 | -0.3209 | 0.1402 |
| Tb927.9.16060 | 3.7398 | 29.9609 | 3.8832 | 13.6492 | 26.6003 | 15.3541 | -0.5984 | 0.1400 |
| Tb927.11.16040 | 890.0822 | 212.2231 | 483.4623 | 538.0409 | 330.0246 | 377.2717 | 0.3499 | 0.1400 |
| Tb927.2.1170 | 9.3496 | 2.4967 | 1.9416 | 3.0821 | 1.8034 | 3.5643 | 0.7223 | 0.1400 |
| Tb927.6.2420 | 858.2936 | 42.4446 | 124.2634 | 302.4829 | 160.5038 | 225.3760 | 0.5754 | 0.1399 |
| Tb927.8.2020 | 37.3984 | 69.9088 | 36.8907 | 37.4251 | 38.3225 | 41.6754 | 0.2829 | 0.1394 |
| Tb927.11.12590 | 269.2686 | 137.3208 | 48.5404 | 221.0283 | 194.3178 | 176.8461 | -0.3787 | 0.1389 |
| Tb927.7.2120 | 488.0493 | 182.2622 | 326.1914 | 281.3487 | 283.1359 | 264.5837 | 0.2678 | 0.1389 |
| Tb927.7.2300 | 18.6992 | 54.9283 | 1.9416 | 27.7386 | 0.9017 | 14.8057 | 0.7899 | 0.1389 |
| Tb927.8.3970 | 9.3496 | 254.6677 | 603.8425 | 242.6027 | 144.7239 | 177.6687 | 0.6192 | 0.1388 |
| Tb927.7.2010 | 46.7480 | 82.3925 | 15.5329 | 48.8728 | 73.0382 | 66.6257 | -0.3921 | 0.1374 |
| Tb927.8.2400 | 327.2361 | 249.6742 | 126.2050 | 235.5580 | 170.8734 | 174.1043 | 0.2765 | 0.1371 |
| Tb927.3.4730 | 100.9757 | 79.8957 | 184.4535 | 123.2827 | 97.8352 | 80.6089 | 0.2802 | 0.1361 |
| Tb927.11.2950 | 65.4472 | 102.3664 | 133.9715 | 124.1633 | 110.9099 | 120.9134 | -0.2395 | 0.1358 |
| Tb927.6.4900 | 24.3090 | 9.9870 | 17.4745 | 12.3283 | 13.5256 | 14.5315 | 0.3743 | 0.1349 |
| Tb927.4.1300 | 93.4960 | 14.9805 | 54.3652 | 62.0816 | 70.7840 | 82.5282 | -0.3943 | 0.1349 |
| Tb927.3.1880 | 56.0976 | 172.2752 | 130.0882 | 117.5589 | 142.9205 | 180.6846 | -0.3047 | 0.1343 |
| Tb927.6.3330 | 179.5124 | 199.7394 | 337.8411 | 253.6101 | 306.5803 | 278.2927 | -0.2245 | 0.1343 |
| Tb927.5.2880 | 1.8699 | 7.4902 | 85.4311 | 62.5219 | 52.2990 | 36.1918 | -0.6668 | 0.1342 |
| Tb927.10.15760 | 7.4797 | 54.9283 | 15.5329 | 15.4103 | 56.8075 | 38.1110 | -0.5185 | 0.1331 |
| Tb927.11.5790 | 226.2604 | 334.5634 | 46.5988 | 152.7825 | 155.9953 | 151.8957 | 0.3969 | 0.1331 |
| Tb927.7.1690 | 231.8702 | 506.8386 | 102.9056 | 201.6553 | 225.4267 | 231.1338 | 0.3521 | 0.1329 |
| Tb927.11.1710 | 172.0327 | 92.3795 | 231.0523 | 173.9167 | 124.4355 | 112.4138 | 0.2746 | 0.1326 |
| Tb927.7.2650 | 14.9594 | 2.4967 | 15.5329 | 3.0821 | 15.3290 | 3.0160 | 0.6465 | 0.1324 |
| Tb927.10.10490 | 1.8699 | 4.9935 | 3.8832 | 2.6418 | 1.3526 | 2.4676 | 0.7056 | 0.1324 |
| Tb927.11.5280 | 14.9594 | 152.3013 | 157.2709 | 214.4238 | 120.8287 | 112.4138 | -0.4661 | 0.1320 |
| Tb927.4.4960 | 44.8781 | 109.8567 | 417.4474 | 73.0890 | 164.1106 | 176.5719 | 0.4681 | 0.1297 |
| Tb927.5.1170 | 1.8699 | 2.4967 | 132.0299 | 94.6635 | 59.5126 | 74.8511 | -0.7445 | 0.1295 |
| Tb927.10.11020 | 35.5285 | 34.9544 | 97.0808 | 81.8949 | 63.1195 | 64.9807 | -0.3202 | 0.1282 |

| | | | | | | | | |
|---|---|---|---|---|---|---|---|---|
| Tb927.5.3350 | 80.4066 | 34.9544 | 118.4386 | 92.0217 | 123.9847 | 76.2220 | -0.3144 | 0.1282 |
| Tb927.9.1660 | 31.7887 | 32.4576 | 23.2994 | 47.9922 | 23.8952 | 35.9176 | -0.3037 | 0.1277 |
| Tb927.4.3330 | 1.8699 | 9.9870 | 46.5988 | 4.8432 | 15.7799 | 16.9992 | 0.6380 | 0.1270 |
| Tb927.5.940 | 3.7398 | 2.4967 | 141.7379 | 36.9848 | 28.8546 | 24.1278 | 0.7213 | 0.1261 |
| Tb927.11.14390 | 192.6018 | 124.8371 | 48.5404 | 103.9097 | 100.0894 | 90.2052 | 0.3156 | 0.1257 |
| Tb927.11.16720 | 1.8699 | 4.9935 | 66.0149 | 66.4846 | 20.7393 | 28.7889 | -0.6646 | 0.1256 |
| Tb927.11.1340 | 194.4717 | 976.2261 | 62.1317 | 257.1325 | 298.9158 | 323.2583 | 0.4861 | 0.1248 |
| Tb927.1.2510 | 16.8293 | 2.4967 | 7.7665 | 11.0074 | 1.3526 | 5.2094 | 0.6447 | 0.1248 |
| Tb927.5.1090 | 271.1385 | 29.9609 | 31.0658 | 151.0213 | 174.4802 | 139.5576 | -0.4822 | 0.1237 |
| Tb927.3.5600 | 33.6586 | 104.8632 | 50.4820 | 57.6787 | 76.6451 | 98.9790 | -0.3152 | 0.1237 |
| Tb927.9.9290 | 72.9269 | 122.3404 | 95.1392 | 70.0070 | 120.3778 | 157.3793 | -0.2652 | 0.1234 |
| Tb927.5.2550 | 41.1383 | 9.9870 | 56.3069 | 34.3430 | 37.8717 | 70.1901 | -0.3973 | 0.1231 |
| Tb927.11.1310 | 140.2440 | 192.2491 | 54.3652 | 137.3722 | 147.4290 | 189.1842 | -0.2972 | 0.1228 |
| Tb927.7.3090 | 198.2116 | 62.4186 | 106.7889 | 36.1042 | 86.5638 | 159.0244 | 0.3847 | 0.1228 |
| Tb927.10.13660 | 1.8699 | 54.9283 | 21.3578 | 0.4403 | 30.2072 | 15.0799 | 0.7662 | 0.1228 |
| Tb927.10.8270 | 3.7398 | 17.4772 | 44.6572 | 49.7534 | 22.9935 | 20.5635 | -0.4997 | 0.1222 |
| Tb927.11.9480 | 271.1385 | 34.9544 | 7.7665 | 228.9536 | 118.1236 | 120.0909 | -0.5714 | 0.1211 |
| Tb927.7.4280 | 11.2195 | 2.4967 | 1.9416 | 3.5224 | 14.8782 | 6.3061 | -0.6309 | 0.1208 |
| Tb927.4.1450 | 3.7398 | 337.0602 | 130.0882 | 147.4989 | 95.5809 | 69.0934 | 0.5912 | 0.1208 |
| Tb927.1.1010 | 123.4148 | 37.4511 | 1.9416 | 59.8802 | 84.3096 | 96.7856 | -0.5635 | 0.1198 |
| Tb927.8.8300 | 91.6261 | 19.9739 | 9.7081 | 32.5819 | 32.4614 | 23.3053 | 0.4649 | 0.1195 |
| Tb927.11.350 | 151.4636 | 109.8567 | 5.8248 | 120.6409 | 131.1983 | 121.7359 | -0.4843 | 0.1182 |
| Tb927.10.2760 | 299.1873 | 94.8762 | 203.8696 | 165.9914 | 216.4096 | 354.5148 | -0.2992 | 0.1182 |
| Tb927.5.800 | 99.1058 | 64.9153 | 1.9416 | 37.8654 | 38.7734 | 37.5627 | 0.5389 | 0.1181 |
| Tb927.5.3210 | 173.9026 | 2.4967 | 120.3802 | 92.4620 | 56.8075 | 53.1909 | 0.5550 | 0.1181 |
| Tb927.5.2660 | 3.7398 | 2.4967 | 85.4311 | 9.6865 | 15.7799 | 32.0791 | 0.6745 | 0.1181 |
| Tb927.6.4630 | 102.8456 | 2.4967 | 23.2994 | 72.2084 | 47.7905 | 67.7225 | -0.5378 | 0.1177 |
| Tb927.8.7090 | 121.5448 | 137.3208 | 236.8771 | 248.3266 | 156.4461 | 177.9428 | -0.2318 | 0.1177 |
| Tb927.10.200 | 16.8293 | 52.4316 | 64.0733 | 40.9475 | 36.5191 | 28.5147 | 0.3282 | 0.1170 |
| Tb927.4.3640 | 1.8699 | 17.4772 | 1.9416 | 0.8806 | 8.1154 | 26.0471 | -0.7554 | 0.1170 |
| Tb927.6.1920 | 622.6836 | 332.0667 | 58.2485 | 468.0340 | 443.6397 | 421.4147 | -0.3959 | 0.1170 |
| Tb927.7.5650 | 194.4717 | 32.4576 | 132.0299 | 107.8724 | 55.4550 | 115.4298 | 0.3684 | 0.1170 |
| Tb927.9.10710 | 115.9351 | 49.9348 | 153.3876 | 75.2905 | 112.2625 | 76.4962 | 0.2798 | 0.1167 |
| Tb927.10.10380 | 170.1628 | 279.6351 | 91.2559 | 254.4907 | 187.1041 | 206.1834 | -0.2634 | 0.1165 |
| Tb927.6.630 | 3.7398 | 2.4967 | 188.3367 | 99.5068 | 112.2625 | 100.3499 | -0.6794 | 0.1162 |
| Tb927.3.4150 | 731.1390 | 157.2947 | 683.4487 | 749.3827 | 597.8315 | 604.2928 | -0.3109 | 0.1130 |
| Tb927.10.7890 | 43.0082 | 14.9805 | 42.7155 | 47.5519 | 36.5191 | 40.3045 | -0.2893 | 0.1129 |
| Tb927.1.4740 | 54.2277 | 14.9805 | 19.4162 | 27.7386 | 27.0512 | 14.5315 | 0.3689 | 0.1129 |
| Tb927.8.6550 | 117.8050 | 24.9674 | 38.8323 | 81.8949 | 39.6751 | 11.2414 | 0.4578 | 0.1126 |
| Tb927.2.1250 | 136.5042 | 134.8241 | 64.0733 | 105.6709 | 128.0423 | 160.1211 | -0.2347 | 0.1124 |
| Tb927.8.680 | 35.5285 | 72.4055 | 29.1242 | 81.4546 | 41.9294 | 44.1430 | -0.2998 | 0.1114 |
| Tb927.2.6220 | 48.6179 | 167.2817 | 44.6572 | 105.6709 | 41.4785 | 55.1102 | 0.3590 | 0.1109 |
| Tb927.11.2230 | 3.7398 | 362.0276 | 436.8635 | 185.3643 | 156.8970 | 202.0707 | 0.5597 | 0.1109 |
| Tb927.10.140 | 13.0894 | 27.4642 | 9.7081 | 17.1715 | 18.4850 | 26.8696 | -0.3419 | 0.1106 |
| Tb927.2.3420 | 157.0733 | 64.9153 | 75.7230 | 65.1637 | 116.7710 | 64.9807 | 0.2751 | 0.1106 |
| Tb927.10.2550 | 24.3090 | 112.3534 | 81.5479 | 60.7608 | 99.6386 | 111.5913 | -0.3247 | 0.1103 |
| Tb927.10.5960 | 3.7398 | 37.4511 | 77.6646 | 33.4624 | 65.8246 | 64.7065 | -0.4653 | 0.1101 |
| Tb927.9.8000 | 5.6098 | 59.9218 | 1.9416 | 33.0222 | 30.6580 | 34.2725 | -0.5571 | 0.1101 |
| Tb927.3.1870 | 14.9594 | 2.4967 | 1.9416 | 10.1268 | 11.7222 | 6.8545 | -0.5346 | 0.1101 |
| Tb927.10.9130 | 201.9514 | 29.9609 | 48.5404 | 88.9397 | 122.1813 | 155.4601 | -0.3821 | 0.1101 |
| Tb927.10.2890 | 373.9841 | 601.7148 | 632.9667 | 537.6006 | 428.7615 | 458.9774 | 0.1738 | 0.1099 |
| Tb927.11.14070 | 39.2683 | 64.9153 | 846.5444 | 223.6700 | 225.4267 | 218.2473 | 0.5112 | 0.1098 |
| Tb927.5.2170 | 5.6098 | 2.4967 | 3.8832 | 1.7612 | 6.7628 | 9.5963 | -0.5846 | 0.1094 |
| Tb927.11.8790 | 125.2847 | 169.7785 | 9.7081 | 66.9249 | 225.4267 | 126.1228 | -0.4596 | 0.1094 |
| Tb927.4.3620 | 1.8699 | 52.4316 | 166.9789 | 67.3652 | 44.1836 | 39.4819 | 0.5519 | 0.1094 |
| Tb927.6.4850 | 13.0894 | 2.4967 | 7.7665 | 7.9253 | 10.3696 | 13.9832 | -0.4395 | 0.1089 |
| Tb927.5.4020 | 566.5859 | 52.4316 | 7.7665 | 129.8871 | 208.7451 | 80.6089 | 0.5814 | 0.1088 |
| Tb927.10.720 | 145.8538 | 34.9544 | 122.3218 | 73.0890 | 150.5850 | 155.4601 | -0.3181 | 0.1087 |
| Tb927.11.4590 | 134.6343 | 164.7850 | 300.9504 | 205.6179 | 220.0164 | 273.0833 | -0.2182 | 0.1085 |
| Tb927.5.3120 | 261.7889 | 9.9870 | 50.4820 | 180.5211 | 142.9205 | 125.8486 | -0.4760 | 0.1084 |
| Tb927.9.13580 | 71.0570 | 74.9023 | 772.7630 | 217.5059 | 210.5485 | 245.3911 | 0.4488 | 0.1080 |
| Tb927.9.2891 | 43.0082 | 44.9414 | 21.3578 | 25.0968 | 59.0618 | 49.3524 | -0.2937 | 0.1080 |
| Tb927.3.1130 | 9.3496 | 9.9870 | 50.4820 | 18.0521 | 44.1836 | 31.8049 | -0.4215 | 0.1077 |
| Tb927.4.3870 | 179.5124 | 197.2426 | 337.8411 | 347.8333 | 229.4843 | 247.5846 | -0.2059 | 0.1077 |
| Tb927.11.15500 | 61.7074 | 274.6416 | 401.9144 | 276.0652 | 155.9953 | 149.9765 | 0.3427 | 0.1073 |
| Tb927.2.3295 | 11.2195 | 14.9805 | 1.9416 | 10.5671 | 6.7628 | 1.9193 | 0.5430 | 0.1066 |
| Tb927.11.13830 | 5.6098 | 14.9805 | 52.4236 | 8.8059 | 37.8717 | 55.9327 | -0.4893 | 0.1057 |
| Tb927.11.16500 | 41.1383 | 219.7133 | 97.0808 | 201.2150 | 128.0423 | 116.8007 | -0.3226 | 0.1057 |
| Tb927.5.2540 | 11.2195 | 29.9609 | 75.7230 | 27.7386 | 61.3161 | 63.3356 | -0.3815 | 0.1056 |
| Tb927.6.4710 | 1.8699 | 259.6612 | 69.8982 | 217.5059 | 177.6362 | 91.0278 | -0.5557 | 0.1051 |
| Tb927.6.4700 | 1.8699 | 204.7328 | 79.6062 | 160.2675 | 107.7539 | 143.1220 | -0.5261 | 0.1051 |
| Tb927.8.7190 | 181.3823 | 2.4967 | 532.0027 | 223.2298 | 146.9782 | 113.7847 | 0.5658 | 0.1051 |
| Tb927.10.8950 | 1.8699 | 9.9870 | 19.4162 | 3.5224 | 27.9529 | 13.9832 | -0.5404 | 0.1048 |
| Tb927.6.5050 | 183.2522 | 7.4902 | 83.4895 | 121.5215 | 150.1342 | 100.0757 | -0.4344 | 0.1048 |
| Tb927.3.4300 | 7.4797 | 12.4837 | 3.8832 | 0.4403 | 8.5662 | 6.5803 | 0.5971 | 0.1047 |

| | | | | | | | | |
|---|---|---|---|---|---|---|---|---|
| Tb927.11.4720 | 11.2195 | 42.4446 | 62.1317 | 112.2753 | 12.6239 | 33.9983 | -0.4575 | 0.1047 |
| Tb927.11.12120 | 87.8863 | 84.8892 | 33.0075 | 100.3873 | 49.5939 | 98.7048 | -0.2765 | 0.1047 |
| Tb927.9.12490 | 104.7156 | 144.8110 | 104.8472 | 89.3800 | 142.9205 | 175.2010 | -0.2059 | 0.1047 |
| Tb927.6.520 | 3.7398 | 102.3664 | 60.1901 | 31.2610 | 34.7157 | 54.2876 | 0.4608 | 0.1047 |
| Tb927.6.2210 | 84.1464 | 29.9609 | 9.7081 | 40.0669 | 54.5533 | 66.6257 | -0.3771 | 0.1033 |
| Tb927.1.3950 | 1.8699 | 7.4902 | 29.1242 | 18.9327 | 21.1901 | 13.4348 | -0.4687 | 0.1031 |
| Tb927.10.16040 | 373.9841 | 119.8436 | 132.0299 | 247.8863 | 220.0164 | 283.7763 | -0.2619 | 0.1031 |
| Tb927.2.3720 | 121.5448 | 9.9870 | 87.3727 | 82.3352 | 173.1277 | 40.0303 | -0.4273 | 0.1031 |
| Tb927.9.4390 | 16.8293 | 124.8371 | 444.6300 | 173.9167 | 131.6492 | 125.5745 | 0.4440 | 0.1031 |
| Tb927.5.4210 | 3.7398 | 14.9805 | 7.7665 | 6.1641 | 8.5662 | 4.6611 | 0.4266 | 0.1028 |
| Tb927.9.3390 | 106.5855 | 12.4837 | 1.9416 | 59.4399 | 93.7775 | 24.6762 | -0.5503 | 0.1016 |
| Tb927.11.13470 | 143.9839 | 9.9870 | 50.4820 | 96.4247 | 84.3096 | 88.2860 | -0.3896 | 0.1016 |
| Tb927.11.11090 | 82.2765 | 84.8892 | 40.7739 | 108.3127 | 50.9464 | 86.9151 | -0.2469 | 0.1014 |
| Tb927.1.1270 | 166.4229 | 72.4055 | 71.8398 | 55.4772 | 123.0830 | 80.8831 | 0.2637 | 0.1014 |
| Tb927.8.7940 | 164.5530 | 69.9088 | 73.7814 | 117.1186 | 114.5167 | 129.4130 | -0.2235 | 0.1011 |
| Tb927.11.8980 | 1565.1235 | 2082.2829 | 1704.7385 | 1748.8532 | 1635.6959 | 1540.0693 | 0.1197 | 0.1007 |
| Tb927.9.7800 | 1.8699 | 79.8957 | 56.3069 | 94.6635 | 62.2178 | 33.7241 | -0.4699 | 0.0988 |
| Tb927.10.3700 | 9.3496 | 327.0732 | 174.7454 | 158.5063 | 251.5762 | 282.4054 | -0.4401 | 0.0988 |
| Tb927.7.7040 | 102.8456 | 37.4511 | 174.7454 | 129.0065 | 155.9953 | 99.2532 | -0.2812 | 0.0988 |
| Tb927.7.5950 | 29.9187 | 7.4902 | 97.0808 | 30.3804 | 40.5768 | 31.8049 | 0.3955 | 0.0988 |
| Tb927.11.8340 | 39.2683 | 17.4772 | 23.2994 | 49.3131 | 3.1560 | 3.0160 | 0.5350 | 0.0988 |
| Tb927.10.14800 | 119.6749 | 37.4511 | 5.8248 | 76.1711 | 79.8010 | 61.6905 | -0.4143 | 0.0982 |
| Tb927.7.7300 | 11.2195 | 19.9739 | 110.6721 | 54.5966 | 82.5062 | 50.4491 | -0.3984 | 0.0982 |
| Tb927.8.7900 | 147.7237 | 57.4251 | 100.9640 | 114.0365 | 125.3372 | 115.9782 | -0.2084 | 0.0982 |
| Tb927.8.2430 | 226.2604 | 124.8371 | 252.4100 | 211.3418 | 214.1553 | 260.4710 | -0.1815 | 0.0982 |
| Tb927.4.520 | 71.0570 | 102.3664 | 122.3218 | 129.8871 | 92.4249 | 112.4138 | -0.1801 | 0.0982 |
| Tb927.11.550 | 63.5773 | 2.4967 | 130.0882 | 112.7156 | 80.2519 | 75.3995 | -0.4475 | 0.0972 |
| Tb927.6.5070 | 29.9187 | 2.4967 | 50.4820 | 28.6192 | 21.6410 | 11.7897 | 0.4308 | 0.0971 |
| Tb927.11.2960 | 35.5285 | 114.8501 | 97.0808 | 121.5215 | 73.4891 | 98.4306 | -0.2513 | 0.0966 |
| Tb927.3.4620 | 5.6098 | 57.4251 | 52.4236 | 35.6639 | 55.0041 | 57.3036 | -0.3654 | 0.0964 |
| Tb927.11.2720 | 76.6667 | 67.4120 | 198.0448 | 161.1481 | 131.6492 | 113.7847 | -0.2455 | 0.0963 |
| Tb927.11.220 | 301.0572 | 571.7539 | 326.1914 | 436.3327 | 542.8274 | 376.9975 | -0.1796 | 0.0956 |
| Tb927.4.770 | 3861.3860 | 1126.0307 | 617.4338 | 1731.6817 | 1337.6818 | 1467.1374 | 0.3053 | 0.0956 |
| Tb927.3.1180 | 194.4717 | 399.4787 | 9.7081 | 181.4017 | 133.9034 | 130.7839 | 0.4349 | 0.0956 |
| Tb927.10.8940 | 136.5042 | 32.4576 | 64.0733 | 129.0065 | 47.3396 | 112.4138 | -0.3042 | 0.0955 |
| Tb927.11.5150 | 1828.7823 | 1071.1023 | 914.5009 | 1076.5222 | 1193.4088 | 1123.5898 | 0.1690 | 0.0955 |
| Tb927.8.3050 | 82.2765 | 107.3599 | 102.9056 | 97.3053 | 107.3031 | 49.0782 | 0.2062 | 0.0944 |
| Tb927.3.2860 | 115.9351 | 142.3143 | 269.8846 | 183.6032 | 218.2130 | 202.8932 | -0.1941 | 0.0929 |
| Tb927.11.7860 | 179.5124 | 958.7490 | 1316.4154 | 750.2633 | 668.6155 | 577.4232 | 0.2980 | 0.0923 |
| Tb927.11.4160 | 355.2849 | 252.1709 | 1287.2911 | 519.9888 | 538.7697 | 498.4593 | 0.2837 | 0.0918 |
| Tb927.10.5910 | 396.4232 | 47.4381 | 240.7603 | 177.8793 | 187.5550 | 189.1842 | 0.3061 | 0.0917 |
| Tb927.11.4710 | 11.2195 | 309.5960 | 225.2274 | 255.3713 | 229.4843 | 232.2305 | -0.3948 | 0.0915 |
| Tb927.9.15380 | 155.2034 | 219.7133 | 460.1629 | 239.0804 | 224.0741 | 257.4551 | 0.2132 | 0.0906 |
| Tb927.7.5080 | 1.8699 | 42.4446 | 33.0075 | 56.7981 | 31.5597 | 15.3541 | -0.4308 | 0.0905 |
| Tb927.6.4880 | 11.2195 | 7.4902 | 13.5913 | 14.0895 | 12.6239 | 13.1606 | -0.2886 | 0.0903 |
| Tb927.10.12920 | 5.6098 | 2.4967 | 23.2994 | 2.6418 | 37.8717 | 5.7578 | -0.5448 | 0.0897 |
| Tb927.8.4790 | 14.9594 | 159.7915 | 56.3069 | 94.2232 | 92.8758 | 102.5433 | -0.3336 | 0.0895 |
| Tb927.10.3140 | 226.2604 | 224.7068 | 310.6585 | 263.2966 | 277.2748 | 291.1792 | -0.1260 | 0.0891 |
| Tb927.7.2520 | 196.3417 | 72.4055 | 58.2485 | 46.6713 | 116.3202 | 107.4786 | 0.2762 | 0.0887 |
| Tb927.11.3790 | 920.0009 | 309.5960 | 135.9131 | 728.2485 | 434.1718 | 513.5392 | -0.2949 | 0.0882 |
| Tb927.9.12160 | 54.2277 | 17.4772 | 52.4236 | 5.2835 | 50.4956 | 40.0303 | 0.3782 | 0.0882 |
| Tb927.11.1970 | 80.4066 | 72.4055 | 1.9416 | 108.7530 | 43.7328 | 55.1102 | -0.4254 | 0.0877 |
| Tb927.11.4610 | 22.4390 | 77.3990 | 62.1317 | 60.3205 | 55.4550 | 73.7544 | -0.2361 | 0.0876 |
| Tb927.11.14430 | 54.2277 | 94.8762 | 438.8051 | 124.1633 | 166.8157 | 178.7654 | 0.3247 | 0.0876 |
| Tb927.9.14100 | 95.3660 | 64.9153 | 7.7665 | 39.6266 | 91.5232 | 83.0766 | -0.3510 | 0.0873 |
| Tb927.7.4070 | 158.9433 | 159.7915 | 145.6212 | 178.3196 | 128.0423 | 114.0589 | 0.1440 | 0.0873 |
| Tb927.1.1920 | 1198.6191 | 349.5439 | 205.8113 | 525.7127 | 458.0670 | 462.5417 | 0.2789 | 0.0873 |
| Tb927.10.9610 | 129.0245 | 209.7263 | 56.3069 | 155.8646 | 103.2454 | 72.6577 | 0.2490 | 0.0866 |
| Tb927.4.3680 | 87.8863 | 14.9805 | 56.3069 | 35.6639 | 43.7328 | 52.3684 | 0.2812 | 0.0866 |
| Tb927.8.2610 | 16.8293 | 157.2947 | 56.3069 | 48.4325 | 119.9270 | 121.4618 | -0.3379 | 0.0866 |
| Tb927.6.2800 | 297.3174 | 154.7980 | 34.9491 | 198.1329 | 187.1041 | 211.9412 | -0.2936 | 0.0864 |
| Tb927.7.4230 | 110.3253 | 62.4186 | 444.6300 | 209.1403 | 117.6727 | 172.4592 | 0.3079 | 0.0857 |
| Tb927.11.15130 | 80.4066 | 22.4707 | 132.0299 | 152.3422 | 45.0853 | 94.0438 | -0.3065 | 0.0854 |
| Tb927.3.1085 | 3.7398 | 57.4251 | 1.9416 | 42.7087 | 23.4444 | 20.5635 | -0.4768 | 0.0852 |
| Tb927.11.11650 | 151.4636 | 47.4381 | 104.8472 | 49.7534 | 166.3649 | 150.5248 | -0.2678 | 0.0852 |
| Tb927.8.3080 | 93.4960 | 64.9153 | 1.9416 | 46.6713 | 17.5833 | 54.5618 | 0.4311 | 0.0852 |
| Tb927.11.15270 | 78.5367 | 7.4902 | 3.8832 | 57.2384 | 33.3631 | 31.2565 | -0.4299 | 0.0849 |
| Tb927.8.3690 | 957.3993 | 32.4576 | 25.2410 | 289.2741 | 259.2407 | 184.2490 | 0.4710 | 0.0848 |
| Tb927.3.3660 | 24.3090 | 441.9233 | 13.5913 | 189.7673 | 193.8669 | 268.4223 | -0.4455 | 0.0846 |
| Tb927.6.2050 | 1.8699 | 14.9805 | 196.1032 | 106.5515 | 93.7775 | 97.6081 | -0.4825 | 0.0843 |
| Tb927.5.1480 | 24.3090 | 92.3795 | 116.4969 | 131.2080 | 60.4143 | 88.8343 | -0.2686 | 0.0843 |
| Tb927.11.16575 | 5.6098 | 87.3860 | 9.7081 | 71.7681 | 40.1259 | 23.8537 | -0.4150 | 0.0840 |
| Tb927.9.4620 | 41.1383 | 169.7785 | 29.1242 | 90.7008 | 129.3949 | 73.2061 | -0.2967 | 0.0840 |
| Tb927.9.14220 | 508.6184 | 249.6742 | 126.2050 | 272.9831 | 277.2748 | 205.9092 | 0.2272 | 0.0840 |
| Tb927.9.3590 | 99.1058 | 27.4642 | 36.8907 | 45.3504 | 49.1430 | 44.4172 | 0.2436 | 0.0840 |

| | | | | | | | | |
|---|---|---|---|---|---|---|---|---|
| Tb927.7.3940 | 48.6179 | 7.4902 | 60.1901 | 15.8506 | 55.9058 | 20.0151 | 0.3515 | 0.0840 |
| Tb927.3.2080 | 74.7968 | 154.7980 | 15.5329 | 15.4103 | 72.1365 | 101.1724 | 0.3724 | 0.0840 |
| Tb927.11.9610 | 134.6343 | 2.4967 | 1.9416 | 71.7681 | 41.9294 | 86.9151 | -0.5244 | 0.0833 |
| Tb927.10.3860 | 67.3171 | 122.3404 | 15.5329 | 55.9175 | 58.6109 | 53.1909 | 0.2845 | 0.0821 |
| Tb927.3.5230 | 327.2361 | 347.0471 | 300.9504 | 364.1243 | 326.4178 | 352.0472 | -0.0974 | 0.0818 |
| Tb927.11.13310 | 61.7074 | 4.9935 | 192.2199 | 48.4325 | 88.3673 | 61.4163 | 0.3888 | 0.0818 |
| Tb927.4.2660 | 91.6261 | 189.7524 | 44.6572 | 65.1637 | 110.0082 | 99.8015 | 0.2400 | 0.0815 |
| Tb927.10.14780 | 1.8699 | 7.4902 | 56.3069 | 35.2236 | 3.1560 | 7.9512 | 0.5089 | 0.0805 |
| Tb927.7.3380 | 56.0976 | 12.4837 | 1.9416 | 15.4103 | 39.6751 | 38.9336 | -0.4083 | 0.0804 |
| Tb927.10.1240 | 1.8699 | 127.3338 | 112.6137 | 81.0143 | 100.9911 | 136.8158 | -0.4015 | 0.0804 |
| Tb927.10.13680 | 59.8375 | 4.9935 | 23.2994 | 15.4103 | 47.7905 | 50.1749 | -0.3531 | 0.0803 |
| Tb927.4.2810 | 87.8863 | 172.2752 | 252.4100 | 286.6323 | 168.6191 | 137.6384 | -0.2100 | 0.0803 |
| Tb927.11.6540 | 185.1221 | 309.5960 | 163.0957 | 291.4755 | 199.2772 | 240.4559 | -0.1562 | 0.0803 |
| Tb927.8.4180 | 3.7398 | 97.3729 | 29.1242 | 69.5667 | 59.5126 | 38.1110 | -0.3699 | 0.0803 |
| Tb927.5.1570 | 119.6749 | 44.9414 | 5.8248 | 45.3504 | 33.8140 | 54.5618 | 0.3516 | 0.0802 |
| Tb927.8.2910 | 11.2195 | 17.4772 | 163.0957 | 95.9844 | 88.8181 | 63.0614 | -0.3666 | 0.0793 |
| Tb927.8.7890 | 162.6831 | 74.9023 | 85.4311 | 114.9171 | 128.9441 | 120.0909 | -0.1670 | 0.0791 |
| Tb927.3.2660 | 179.5124 | 411.9624 | 524.2362 | 377.7734 | 330.9263 | 273.0833 | 0.1841 | 0.0791 |
| Tb927.6.4840 | 20.5691 | 14.9805 | 15.5329 | 15.4103 | 14.4273 | 14.2574 | 0.2194 | 0.0791 |
| Tb927.10.1060 | 16.8293 | 199.7394 | 27.1826 | 88.0591 | 29.7563 | 71.0126 | 0.3617 | 0.0790 |
| Tb927.9.9080 | 415.1224 | 64.9153 | 19.4162 | 78.3726 | 145.6256 | 163.4113 | 0.3678 | 0.0790 |
| Tb927.6.1290 | 29.9187 | 34.9544 | 81.5479 | 47.1116 | 24.7969 | 52.6426 | 0.2351 | 0.0790 |
| Tb927.10.16170 | 41.1383 | 27.4642 | 60.1901 | 78.8129 | 13.0747 | 10.1447 | 0.3412 | 0.0788 |
| Tb927.11.11520 | 123.4148 | 2.4967 | 64.0733 | 48.4325 | 28.4038 | 69.0934 | 0.3847 | 0.0788 |
| Tb927.6.990 | 1.8699 | 2.4967 | 1.9416 | 0.4403 | 1.8034 | 1.9193 | 0.5766 | 0.0788 |
| Tb927.10.1250 | 41.1383 | 87.3860 | 1.9416 | 54.1563 | 8.1154 | 34.5467 | 0.4246 | 0.0782 |
| Tb927.4.5080 | 9.3496 | 32.4576 | 15.5329 | 43.1489 | 18.0341 | 9.5963 | -0.3162 | 0.0779 |
| Tb927.2.5260 | 7.4797 | 59.9218 | 87.3727 | 81.8949 | 47.3396 | 61.4163 | -0.3031 | 0.0779 |
| Tb927.3.1810 | 29.9187 | 22.4707 | 11.6497 | 19.3730 | 28.8546 | 26.5955 | -0.2251 | 0.0779 |
| Tb927.9.12850 | 562.8461 | 179.7654 | 273.7678 | 301.1620 | 259.2407 | 332.3062 | 0.1889 | 0.0779 |
| Tb927.5.289b | 31.7887 | 17.4772 | 23.2994 | 21.1342 | 12.6239 | 28.2405 | 0.2313 | 0.0779 |
| Tb927.7.2250 | 1.8699 | 157.2947 | 15.5329 | 38.3057 | 46.4379 | 43.5946 | 0.4380 | 0.0779 |
| Tb927.10.10540 | 1.8699 | 4.9935 | 1.9416 | 4.4030 | 3.6068 | 3.5643 | -0.4371 | 0.0777 |
| Tb927.2.4560 | 115.9351 | 4.9935 | 54.3652 | 131.2080 | 58.6109 | 35.9176 | -0.3586 | 0.0774 |
| Tb927.9.7720 | 893.8220 | 706.5780 | 543.6524 | 879.2698 | 732.1858 | 717.8033 | -0.1193 | 0.0772 |
| Tb927.11.6280 | 97.2359 | 112.3534 | 528.1194 | 202.9762 | 177.1854 | 235.7948 | 0.2612 | 0.0769 |
| Tb927.10.8920 | 28.0488 | 7.4902 | 366.9653 | 143.5363 | 179.4396 | 211.9412 | -0.4089 | 0.0768 |
| Tb927.9.12400 | 1.8699 | 92.3795 | 279.5926 | 178.3196 | 185.3007 | 132.9773 | -0.4093 | 0.0764 |
| Tb927.11.13650 | 5.6098 | 17.4772 | 19.4162 | 15.4103 | 21.6410 | 13.7090 | -0.2649 | 0.0764 |
| Tb927.10.5310 | 76.6667 | 17.4772 | 81.5479 | 52.8354 | 74.8417 | 80.0606 | -0.2333 | 0.0763 |
| Tb927.10.11560 | 99.1058 | 57.4251 | 99.0224 | 92.4620 | 64.9229 | 73.7544 | 0.1517 | 0.0761 |
| Tb927.7.6740 | 63.5773 | 114.8501 | 50.4820 | 143.0960 | 54.5533 | 66.8999 | -0.2139 | 0.0756 |
| Tb927.7.5780 | 123.4148 | 2.4967 | 3.8832 | 69.1264 | 48.6922 | 59.4971 | -0.4447 | 0.0755 |
| Tb927.8.7970 | 102.8456 | 27.4642 | 215.5193 | 147.0587 | 147.4290 | 118.9941 | -0.2537 | 0.0755 |
| Tb927.8.5160 | 340.3255 | 604.2116 | 186.3951 | 338.5871 | 355.7233 | 302.6948 | 0.1800 | 0.0755 |
| Tb927.11.17016 | 143.9839 | 7.4902 | 3.8832 | 47.5519 | 17.5833 | 50.1749 | 0.4338 | 0.0755 |
| Tb927.10.8970 | 1.8699 | 14.9805 | 15.5329 | 3.9627 | 22.9935 | 14.8057 | -0.3787 | 0.0753 |
| Tb927.2.3930 | 57.9675 | 29.9609 | 1.9416 | 38.7460 | 26.6003 | 48.8040 | -0.3445 | 0.0749 |
| Tb927.7.5350 | 517.9680 | 901.3239 | 419.3890 | 607.6076 | 517.1288 | 538.4896 | 0.1432 | 0.0745 |
| Tb927.8.6036 | 89.7562 | 49.9348 | 182.5119 | 95.9844 | 82.5062 | 103.0917 | 0.1986 | 0.0745 |
| Tb927.8.7920 | 218.7807 | 99.8697 | 79.6062 | 118.8797 | 114.5167 | 119.8167 | 0.1761 | 0.0737 |
| Tb927.6.3620 | 166.4229 | 129.8306 | 114.5553 | 36.5445 | 206.0400 | 107.2044 | 0.2326 | 0.0732 |
| Tb927.10.5870 | 9.3496 | 17.4772 | 58.2485 | 26.4177 | 16.6816 | 62.2389 | -0.3072 | 0.0723 |
| Tb927.3.720 | 5.6098 | 77.3990 | 48.5404 | 46.6713 | 32.0106 | 27.6922 | 0.2991 | 0.0723 |
| Tb927.3.4040 | 41.1383 | 57.4251 | 3.8832 | 50.1937 | 36.5191 | 38.3852 | -0.2957 | 0.0723 |
| Tb927.4.1520 | 41.1383 | 22.4707 | 71.8398 | 58.5593 | 50.9464 | 46.3364 | -0.1918 | 0.0723 |
| Tb927.9.12280 | 43.0082 | 7.4902 | 1.9416 | 18.9327 | 16.6816 | 4.3869 | 0.4037 | 0.0723 |
| Tb927.6.3020 | 192.6018 | 584.2376 | 345.6076 | 495.7726 | 415.6868 | 350.4021 | -0.1708 | 0.0722 |
| Tb927.3.5120 | 142.1140 | 167.2817 | 333.9579 | 233.7968 | 154.1918 | 186.9908 | 0.1632 | 0.0722 |
| Tb927.4.2750 | 119.6749 | 19.9739 | 710.6313 | 291.0352 | 179.4396 | 197.6838 | 0.3487 | 0.0722 |
| Tb927.5.1890 | 9.3496 | 67.4120 | 64.0733 | 15.8506 | 34.2649 | 63.8839 | 0.2981 | 0.0720 |
| Tb927.4.5070 | 336.5857 | 19.9739 | 320.3666 | 238.1998 | 143.3714 | 170.2658 | 0.2966 | 0.0717 |
| Tb927.11.13530 | 5.6098 | 7.4902 | 33.0075 | 26.8580 | 0.4509 | 6.3061 | 0.4621 | 0.0713 |
| Tb927.10.4460 | 9.3496 | 4.9935 | 52.4236 | 10.1268 | 13.0747 | 29.6114 | 0.3434 | 0.0709 |
| Tb927.10.15110 | 24.3090 | 32.4576 | 106.7889 | 55.0369 | 44.1836 | 40.5786 | 0.2308 | 0.0707 |
| Tb927.9.12820 | 71.0570 | 47.4381 | 99.0224 | 50.6340 | 85.6621 | 109.9462 | -0.1754 | 0.0701 |
| Tb927.11.1350 | 1.8699 | 42.4446 | 3.8832 | 2.2015 | 20.7393 | 12.0639 | 0.4423 | 0.0701 |
| Tb927.10.15940 | 5.6098 | 44.9414 | 42.7155 | 14.5297 | 56.8075 | 42.4979 | -0.2945 | 0.0685 |
| Tb927.4.4670 | 44.8781 | 62.4186 | 31.0658 | 27.2983 | 39.6751 | 92.9470 | -0.2174 | 0.0685 |
| Tb927.9.3620 | 93.4960 | 209.7263 | 262.1181 | 221.9089 | 215.9587 | 192.2002 | -0.1575 | 0.0685 |
| Tb927.11.14870 | 342.1955 | 654.1464 | 351.4324 | 522.6306 | 447.6974 | 500.9269 | -0.1287 | 0.0679 |
| Tb927.7.7360 | 289.8377 | 132.3273 | 5.8248 | 232.9162 | 134.8051 | 170.5400 | -0.3303 | 0.0679 |
| Tb927.11.14640 | 112.1952 | 14.9805 | 1.9416 | 68.2458 | 30.6580 | 68.8192 | -0.3731 | 0.0676 |
| Tb927.10.700 | 1.8699 | 59.9218 | 104.8472 | 89.3800 | 64.0212 | 55.9327 | -0.3299 | 0.0666 |
| Tb927.10.8230 | 244.9596 | 294.6156 | 285.4175 | 283.1099 | 258.7898 | 233.8756 | 0.0880 | 0.0660 |

| | | | | | | | | |
|---|---|---|---|---|---|---|---|---|
| Tb927.4.3300 | 80.4066 | 202.2361 | 122.3218 | 122.4021 | 177.1854 | 148.3314 | -0.1509 | 0.0657 |
| Tb927.7.1800 | 1.8699 | 39.9479 | 17.4745 | 4.4030 | 58.6109 | 13.9832 | -0.3873 | 0.0652 |
| Tb927.9.2055 | 71.0570 | 34.9544 | 66.0149 | 26.8580 | 79.8010 | 44.4172 | 0.1939 | 0.0652 |
| Tb927.7.2730 | 190.7319 | 109.8567 | 242.7020 | 239.9610 | 192.5144 | 166.1531 | -0.1360 | 0.0643 |
| Tb927.7.1650 | 132.7644 | 72.4055 | 83.4895 | 50.6340 | 130.2966 | 76.4962 | 0.1689 | 0.0638 |
| Tb927.10.8115 | 13.0894 | 7.4902 | 58.2485 | 8.8059 | 24.7969 | 65.2548 | -0.3225 | 0.0637 |
| Tb927.6.3910 | 11.2195 | 74.9023 | 95.1392 | 87.6188 | 34.7157 | 93.4954 | -0.2551 | 0.0636 |
| Tb927.9.8330 | 110.3253 | 99.8697 | 71.8398 | 45.7907 | 91.9741 | 114.6073 | 0.1583 | 0.0635 |
| Tb927.10.12500 | 31.7887 | 9.9870 | 5.8248 | 3.5224 | 27.5021 | 28.7889 | -0.3231 | 0.0626 |
| Tb927.5.3700 | 13.0894 | 72.4055 | 137.8547 | 104.7903 | 34.7157 | 46.3364 | 0.2652 | 0.0626 |
| Tb927.2.2220 | 31.7887 | 109.8567 | 71.8398 | 30.8207 | 61.3161 | 92.3987 | 0.2026 | 0.0616 |
| Tb927.4.1720 | 319.7564 | 69.9088 | 182.5119 | 235.9983 | 173.1277 | 240.7301 | -0.1806 | 0.0615 |
| Tb927.6.1070 | 516.0981 | 1076.0958 | 2597.8817 | 1186.5960 | 1353.4617 | 1144.4275 | 0.1856 | 0.0615 |
| Tb927.9.6470 | 162.6831 | 2.4967 | 64.0733 | 99.0665 | 101.8929 | 83.0766 | -0.3048 | 0.0605 |
| Tb927.7.6890 | 86.0163 | 2.4967 | 83.4895 | 112.7156 | 40.1259 | 59.7712 | -0.3003 | 0.0605 |
| Tb927.9.13030 | 147.7237 | 117.3469 | 75.7230 | 122.8424 | 111.8116 | 135.4449 | -0.1194 | 0.0605 |
| Tb927.10.11440 | 67.3171 | 92.3795 | 62.1317 | 85.8576 | 47.7905 | 67.9966 | 0.1322 | 0.0605 |
| Tb927.10.2650 | 97.2359 | 2.4967 | 81.5479 | 70.4473 | 37.4208 | 40.3045 | 0.2965 | 0.0605 |
| Tb927.11.8040 | 41.1383 | 29.9609 | 3.8832 | 19.3730 | 38.3225 | 31.5307 | -0.2529 | 0.0603 |
| Tb927.10.10620 | 215.0409 | 44.9414 | 151.4460 | 136.0513 | 190.2601 | 141.7511 | -0.1815 | 0.0603 |
| Tb927.6.3580 | 125.2847 | 586.7344 | 295.1256 | 337.7065 | 229.4843 | 320.7906 | 0.1795 | 0.0602 |
| Tb927.7.4480 | 1.8699 | 67.4120 | 29.1242 | 31.7013 | 41.9294 | 45.7881 | -0.2907 | 0.0597 |
| Tb927.6.2410 | 59.8375 | 14.9805 | 21.3578 | 48.8728 | 16.2307 | 16.9992 | 0.2391 | 0.0597 |
| Tb927.10.4160 | 1.8699 | 69.9088 | 69.8982 | 39.6266 | 60.4143 | 72.6577 | -0.2900 | 0.0590 |
| Tb927.3.1070 | 271.1385 | 332.0667 | 440.7467 | 331.5424 | 450.8533 | 338.3382 | -0.1020 | 0.0590 |
| Tb927.10.13320 | 61.7074 | 79.8957 | 246.5852 | 114.9171 | 91.5232 | 135.7191 | 0.1835 | 0.0590 |
| Tb927.8.7110 | 744.2284 | 704.0813 | 460.1629 | 543.3245 | 705.5855 | 532.7318 | 0.0990 | 0.0583 |
| Tb927.9.10490 | 172.0327 | 19.9739 | 21.3578 | 128.5662 | 59.0618 | 68.8192 | -0.2605 | 0.0580 |
| Tb927.11.3670 | 1.8699 | 14.9805 | 11.6497 | 2.6418 | 27.5021 | 5.7578 | -0.3438 | 0.0575 |
| Tb927.2.3400 | 250.5694 | 177.2687 | 95.1392 | 142.6557 | 147.8799 | 186.1682 | 0.1335 | 0.0575 |
| Tb927.11.11470 | 1.8699 | 79.8957 | 126.2050 | 73.9696 | 91.0724 | 89.3827 | -0.2921 | 0.0572 |
| Tb927.4.2190 | 256.1791 | 42.4446 | 60.1901 | 181.4017 | 101.8929 | 132.7031 | -0.2097 | 0.0572 |
| Tb927.5.760 | 31.7887 | 47.4381 | 46.5988 | 22.0148 | 18.9358 | 68.2708 | 0.1968 | 0.0572 |
| Tb927.8.2850 | 282.3580 | 44.9414 | 380.5567 | 249.2072 | 185.7516 | 180.1363 | 0.2048 | 0.0572 |
| Tb927.11.540 | 108.4554 | 2.4967 | 7.7665 | 12.7686 | 45.5362 | 35.6434 | 0.3434 | 0.0572 |
| Tb927.8.7930 | 177.6425 | 79.8957 | 73.7814 | 108.3127 | 132.1000 | 124.7519 | -0.1364 | 0.0570 |
| Tb927.2.3305 | 9.3496 | 4.9935 | 3.8832 | 16.2909 | 3.6068 | 3.0160 | -0.3153 | 0.0567 |
| Tb927.11.16990 | 78.5367 | 92.3795 | 19.4162 | 70.0070 | 91.9741 | 53.4651 | -0.1826 | 0.0565 |
| Tb927.3.4550 | 172.0327 | 44.9414 | 3.8832 | 95.1038 | 87.4655 | 86.3667 | -0.2819 | 0.0565 |
| Tb927.10.14450 | 345.9353 | 69.9088 | 172.8038 | 267.6996 | 212.3519 | 184.2490 | -0.1712 | 0.0564 |
| Tb927.11.16950 | 140.2440 | 72.4055 | 161.1541 | 133.8498 | 123.0830 | 86.6409 | 0.1275 | 0.0562 |
| Tb927.9.13225 | 7.4797 | 57.4251 | 29.1242 | 36.5445 | 19.8375 | 23.8537 | 0.2155 | 0.0546 |
| Tb927.1.1150 | 254.3092 | 147.3078 | 186.3951 | 145.7378 | 220.9181 | 181.5072 | 0.1042 | 0.0545 |
| Tb927.2.2910 | 43.0082 | 721.5585 | 93.1975 | 308.2068 | 205.1383 | 205.6350 | 0.2527 | 0.0544 |
| Tb927.6.3510 | 114.0652 | 69.9088 | 83.4895 | 87.1785 | 107.7539 | 92.9470 | -0.1002 | 0.0536 |
| Tb927.1.2430 | 14.9594 | 2.4967 | 5.8248 | 7.9253 | 5.4102 | 6.5803 | 0.2543 | 0.0535 |
| Tb927.9.2490 | 54.2277 | 77.3990 | 34.9491 | 37.8654 | 73.0382 | 71.8352 | -0.1417 | 0.0533 |
| Tb927.11.10600 | 7.4797 | 197.2426 | 124.2634 | 83.6561 | 172.6768 | 132.9773 | -0.2458 | 0.0530 |
| Tb927.7.7270 | 392.6833 | 716.5650 | 166.9789 | 325.3783 | 367.4455 | 456.2356 | 0.1498 | 0.0522 |
| Tb927.11.11100 | 100.9757 | 9.9870 | 83.4895 | 44.4698 | 73.9399 | 107.4786 | -0.2106 | 0.0520 |
| Tb927.1.3010 | 129.0245 | 262.1579 | 137.8547 | 149.2601 | 208.7451 | 128.0421 | 0.1187 | 0.0520 |
| Tb927.7.4640 | 14.9594 | 42.4446 | 50.4820 | 42.7087 | 28.4038 | 24.9504 | 0.1640 | 0.0520 |
| Tb927.10.8790 | 170.1628 | 29.9609 | 25.2410 | 84.5367 | 111.8116 | 64.7065 | -0.2070 | 0.0513 |
| Tb927.11.210 | 46.7480 | 34.9544 | 5.8248 | 47.1116 | 38.7734 | 15.9024 | -0.2172 | 0.0512 |
| Tb927.11.1010 | 37.3984 | 62.4186 | 36.8907 | 44.4698 | 60.8652 | 42.2237 | -0.1195 | 0.0509 |
| Tb927.5.3840 | 353.4150 | 72.4055 | 104.8472 | 228.9536 | 97.8352 | 142.8478 | 0.1788 | 0.0508 |
| Tb927.2.4580 | 121.5448 | 57.4251 | 9.7081 | 152.3422 | 19.3867 | 53.1909 | -0.2522 | 0.0506 |
| Tb927.10.7750 | 7.4797 | 12.4837 | 42.7155 | 28.1789 | 15.7799 | 10.1447 | 0.2209 | 0.0506 |
| Tb927.5.500 | 86.0163 | 2.4967 | 11.6497 | 14.0895 | 32.0106 | 36.7401 | 0.2812 | 0.0506 |
| Tb927.7.190 | 78.5367 | 47.4381 | 83.4895 | 57.6787 | 79.3502 | 58.6745 | 0.1063 | 0.0492 |
| Tb927.11.530 | 43.0082 | 27.4642 | 46.5988 | 39.1863 | 17.1324 | 49.3524 | 0.1506 | 0.0491 |
| Tb927.10.730 | 164.5530 | 2.4967 | 27.1826 | 33.0222 | 103.2454 | 99.2532 | -0.2741 | 0.0473 |
| Tb927.4.3490 | 72.9269 | 17.4772 | 5.8248 | 48.4325 | 41.0277 | 23.3053 | -0.2208 | 0.0472 |
| Tb927.9.4920 | 48.6179 | 39.9479 | 21.3578 | 2.2015 | 54.5533 | 35.9176 | 0.2456 | 0.0470 |
| Tb927.6.4860 | 24.3090 | 2.4967 | 17.4745 | 13.6492 | 10.8205 | 14.5315 | 0.2048 | 0.0469 |
| Tb927.9.14160 | 151.4636 | 27.4642 | 83.4895 | 95.9844 | 92.4249 | 104.4626 | -0.1521 | 0.0468 |
| Tb927.2.4410 | 514.2282 | 332.0667 | 283.4759 | 391.8629 | 362.0352 | 310.0976 | 0.0878 | 0.0468 |
| Tb927.10.1960 | 72.9269 | 22.4707 | 1.9416 | 39.6266 | 36.0683 | 39.4819 | -0.2386 | 0.0466 |
| Tb927.10.2750 | 3.7398 | 29.9609 | 3.8832 | 14.0895 | 10.3696 | 6.5803 | 0.2474 | 0.0465 |
| Tb927.8.6680 | 5.6098 | 34.9544 | 1.9416 | 3.5224 | 21.6410 | 25.7729 | -0.2853 | 0.0465 |
| Tb927.5.2690 | 119.6749 | 446.9168 | 1432.9123 | 940.4709 | 668.1646 | 670.3702 | -0.1886 | 0.0465 |
| Tb927.4.2970 | 67.3171 | 69.9088 | 60.1901 | 84.5367 | 64.4720 | 60.8680 | -0.0887 | 0.0462 |
| Tb927.10.11120 | 142.1140 | 2.4967 | 17.4745 | 3.5224 | 66.7263 | 60.5938 | 0.3122 | 0.0462 |
| Tb927.7.4760 | 329.1060 | 224.7068 | 423.2722 | 369.8481 | 398.1035 | 273.6317 | -0.0899 | 0.0457 |
| Tb927.8.3100 | 57.9675 | 39.9479 | 1.9416 | 44.4698 | 9.0171 | 30.4340 | 0.2496 | 0.0457 |

| | | | | | | | | |
|---|---|---|---|---|---|---|---|---|
| Tb927.6.4870 | 24.3090 | 2.4967 | 7.7665 | 12.3283 | 12.1730 | 16.1766 | -0.2107 | 0.0451 |
| Tb927.9.5170 | 127.1546 | 29.9609 | 232.9939 | 158.0660 | 113.1642 | 76.7704 | 0.1686 | 0.0451 |
| Tb927.11.8080 | 143.9839 | 9.9870 | 1.9416 | 34.7833 | 38.7734 | 55.3844 | 0.2777 | 0.0451 |
| Tb927.8.4030 | 16.8293 | 4.9935 | 5.8248 | 24.6565 | 1.8034 | 7.1287 | -0.2663 | 0.0450 |
| Tb927.10.4420 | 46.7480 | 2.4967 | 1.9416 | 8.3656 | 31.1089 | 23.0311 | -0.2765 | 0.0437 |
| Tb927.9.10000 | 200.0815 | 147.3078 | 15.5329 | 93.3426 | 123.0830 | 104.4626 | 0.1771 | 0.0427 |
| Tb927.11.760 | 1.8699 | 14.9805 | 85.4311 | 29.0595 | 7.6645 | 48.5299 | 0.2636 | 0.0427 |
| Tb927.11.3330 | 334.7158 | 84.8892 | 71.8398 | 288.3935 | 154.1918 | 107.4786 | -0.1601 | 0.0425 |
| Tb927.10.14300 | 402.0329 | 24.9674 | 165.0373 | 221.0283 | 262.3966 | 188.9100 | -0.1812 | 0.0424 |
| Tb927.11.6480 | 89.7562 | 84.8892 | 11.6497 | 70.4473 | 41.4785 | 54.0135 | 0.1644 | 0.0422 |
| Tb927.2.650 | 5.6098 | 9.9870 | 7.7665 | 15.4103 | 1.8034 | 9.8705 | -0.2248 | 0.0417 |
| Tb927.2.4850 | 254.3092 | 257.1644 | 170.8622 | 196.3717 | 228.5826 | 293.9210 | -0.0771 | 0.0417 |
| Tb927.6.490 | 33.6586 | 39.9479 | 9.7081 | 18.9327 | 32.4614 | 23.5795 | 0.1439 | 0.0407 |
| Tb927.7.1070 | 276.7482 | 59.9218 | 46.5988 | 199.4538 | 109.5574 | 119.5425 | -0.1581 | 0.0406 |
| Tb927.6.4010 | 228.1303 | 222.2100 | 54.3652 | 132.9692 | 146.9782 | 182.3297 | 0.1250 | 0.0404 |
| Tb927.9.6150 | 52.3578 | 97.3729 | 99.0224 | 90.2605 | 99.6386 | 74.0286 | -0.0886 | 0.0400 |
| Tb927.2.2460 | 295.4475 | 44.9414 | 54.3652 | 108.7530 | 122.1813 | 123.6552 | 0.1579 | 0.0399 |
| Tb927.10.14980 | 643.2527 | 132.3273 | 184.4535 | 386.5793 | 318.7533 | 348.2086 | -0.1325 | 0.0396 |
| Tb927.11.17010 | 7.4797 | 29.9609 | 38.8323 | 23.3357 | 28.8546 | 31.5307 | -0.1414 | 0.0385 |
| Tb927.9.8190 | 396.4232 | 149.8045 | 42.7155 | 197.6926 | 256.9864 | 199.0547 | -0.1495 | 0.0383 |
| Tb927.10.4700 | 5.6098 | 4.9935 | 3.8832 | 0.4403 | 10.8205 | 0.5484 | 0.3053 | 0.0383 |
| Tb927.9.9400 | 50.4879 | 4.9935 | 5.8248 | 2.2015 | 7.2137 | 64.7065 | -0.2699 | 0.0381 |
| Tb927.4.4060 | 33.6586 | 212.2231 | 60.1901 | 114.9171 | 92.4249 | 68.2708 | 0.1452 | 0.0381 |
| Tb927.10.9390 | 80.4066 | 29.9609 | 1.9416 | 52.3951 | 19.3867 | 25.4987 | 0.2102 | 0.0381 |
| Tb927.9.5630 | 1.8699 | 39.9479 | 40.7739 | 25.5371 | 22.9935 | 23.8537 | 0.1834 | 0.0371 |
| Tb927.10.15860 | 1.8699 | 24.9674 | 44.6572 | 18.9327 | 40.5768 | 21.9344 | -0.1893 | 0.0369 |
| Tb927.10.10120 | 87.8863 | 34.9544 | 5.8248 | 37.4251 | 79.8010 | 28.5147 | -0.1761 | 0.0361 |
| Tb927.6.900 | 106.5855 | 222.2100 | 38.8323 | 165.5511 | 81.1536 | 154.6375 | -0.1312 | 0.0361 |
| Tb927.5.4170 | 1.8699 | 7.4902 | 3.8832 | 2.2015 | 9.0171 | 3.8385 | -0.2140 | 0.0336 |
| Tb927.5.4410 | 11.2195 | 52.4316 | 3.8832 | 12.7686 | 24.7969 | 21.3860 | 0.1761 | 0.0335 |
| Tb927.5.1310 | 274.8783 | 209.7263 | 248.5268 | 257.1325 | 286.2919 | 156.5568 | 0.0690 | 0.0332 |
| Tb927.10.4730 | 67.3171 | 22.4707 | 23.2994 | 37.8654 | 37.4208 | 30.1598 | 0.1119 | 0.0332 |
| Tb927.10.13335 | 9.3496 | 9.9870 | 62.1317 | 47.5519 | 26.6003 | 17.5475 | -0.1622 | 0.0325 |
| Tb927.6.4890 | 18.6992 | 9.9870 | 15.5329 | 11.0074 | 13.9765 | 16.1766 | 0.1147 | 0.0325 |
| Tb927.10.2010 | 555.3664 | 287.1253 | 50.4820 | 266.3787 | 255.1830 | 292.0017 | 0.1346 | 0.0325 |
| Tb927.11.12400 | 7.4797 | 74.9023 | 1.9416 | 4.4030 | 32.9123 | 34.2725 | 0.2235 | 0.0321 |
| Tb927.9.6510 | 547.8867 | 99.8697 | 207.7529 | 379.9749 | 238.9523 | 308.4525 | -0.1145 | 0.0321 |
| Tb927.8.3340 | 271.1385 | 109.8567 | 196.1032 | 111.3947 | 246.1659 | 185.6199 | 0.0902 | 0.0320 |
| Tb927.10.6400 | 158.9433 | 47.4381 | 168.9206 | 193.7300 | 92.4249 | 118.1716 | -0.1030 | 0.0312 |
| Tb927.6.4170 | 334.7158 | 604.2116 | 196.1032 | 387.9002 | 330.9263 | 350.9504 | 0.0834 | 0.0312 |
| Tb927.8.3800 | 31.7887 | 14.9805 | 52.4236 | 33.9027 | 28.4038 | 30.9823 | 0.1012 | 0.0312 |
| Tb927.4.2710 | 185.1221 | 19.9739 | 13.5913 | 29.0595 | 78.4485 | 87.1893 | 0.1709 | 0.0312 |
| Tb927.3.5040 | 28.0488 | 44.9414 | 549.4772 | 298.5203 | 200.6297 | 200.6998 | -0.1680 | 0.0311 |
| Tb927.11.15550 | 39.2683 | 1173.4688 | 291.2423 | 726.4874 | 488.7250 | 463.0901 | -0.1592 | 0.0311 |
| Tb927.10.2410 | 237.4799 | 12.4837 | 36.8907 | 103.0291 | 88.3673 | 129.6872 | -0.1591 | 0.0311 |
| Tb927.6.3780 | 56.0976 | 262.1579 | 143.6796 | 158.5063 | 162.3072 | 172.4592 | -0.0992 | 0.0311 |
| Tb927.10.2020 | 592.7648 | 254.6677 | 50.4820 | 269.4608 | 257.4373 | 294.4694 | 0.1290 | 0.0311 |
| Tb927.3.4320 | 3.7398 | 2.4967 | 5.8248 | 1.7612 | 7.2137 | 4.9352 | -0.1895 | 0.0304 |
| Tb927.8.6990 | 91.6261 | 14.9805 | 19.4162 | 33.4624 | 42.8311 | 39.7561 | 0.1278 | 0.0300 |
| Tb927.11.8180 | 16.8293 | 2.4967 | 1.9416 | 2.2015 | 0.9017 | 15.0799 | 0.2299 | 0.0289 |
| Tb927.8.3480 | 205.6913 | 59.9218 | 108.7305 | 126.3648 | 110.0082 | 118.1716 | 0.0834 | 0.0287 |
| Tb927.1.4500 | 5.6098 | 2.4967 | 3.8832 | 0.4403 | 6.7628 | 3.2902 | 0.2094 | 0.0279 |
| Tb927.10.470 | 744.2284 | 1076.0958 | 1275.6415 | 1014.0002 | 996.8367 | 981.2903 | 0.0490 | 0.0276 |
| Tb927.8.2730 | 317.8865 | 77.3990 | 118.4386 | 205.1776 | 161.4055 | 180.9588 | -0.0887 | 0.0268 |
| Tb927.8.5500 | 18.6992 | 117.3469 | 40.7739 | 102.1485 | 47.3396 | 40.8528 | -0.1145 | 0.0262 |
| Tb927.9.15330 | 16.8293 | 39.9479 | 5.8248 | 4.8432 | 22.9935 | 28.2405 | 0.1421 | 0.0260 |
| Tb927.6.3590 | 24.3090 | 22.4707 | 7.7665 | 24.6565 | 1.8034 | 22.4828 | 0.1512 | 0.0258 |
| Tb927.6.1240 | 54.2277 | 92.3795 | 9.7081 | 39.6266 | 100.9911 | 29.3373 | -0.1254 | 0.0257 |
| Tb927.8.8120 | 112.1952 | 42.4446 | 3.8832 | 67.3652 | 66.7263 | 40.5786 | -0.1373 | 0.0256 |
| Tb927.1.4400 | 108.4554 | 9.9870 | 147.5628 | 67.3652 | 108.2048 | 70.1901 | 0.1189 | 0.0252 |
| Tb927.6.1620 | 97.2359 | 64.9153 | 11.6497 | 67.3652 | 74.8417 | 44.9655 | -0.1064 | 0.0251 |
| Tb927.9.7810 | 3.7398 | 22.4707 | 25.2410 | 22.4551 | 5.8611 | 27.6922 | -0.1331 | 0.0249 |
| Tb927.10.5520 | 437.5614 | 142.3143 | 318.4250 | 315.6918 | 307.0311 | 319.4197 | -0.0662 | 0.0243 |
| Tb927.10.1430 | 125.2847 | 47.4381 | 83.4895 | 93.3426 | 77.5468 | 75.3995 | 0.0648 | 0.0236 |
| Tb927.5.1350 | 299.1873 | 234.6938 | 464.0461 | 310.8485 | 371.0523 | 353.1439 | -0.0510 | 0.0235 |
| Tb927.5.4260 | 5.6098 | 14.9805 | 1.9416 | 6.6044 | 7.2137 | 6.3061 | 0.1255 | 0.0218 |
| Tb927.10.7940 | 16.8293 | 17.4772 | 46.5988 | 43.1489 | 4.0577 | 27.4180 | 0.1195 | 0.0215 |
| Tb927.11.12040 | 57.9675 | 42.4446 | 7.7665 | 50.6340 | 32.9123 | 31.8049 | -0.0932 | 0.0205 |
| Tb927.1.3310 | 989.1880 | 861.3760 | 864.0189 | 985.8213 | 928.3070 | 855.9901 | -0.0287 | 0.0203 |
| Tb927.6.460 | 44.8781 | 27.4642 | 11.6497 | 25.5371 | 33.3631 | 20.8377 | 0.0793 | 0.0199 |
| Tb927.8.7250 | 132.7644 | 2.4967 | 130.0882 | 72.6487 | 135.7069 | 80.3348 | -0.1180 | 0.0195 |
| Tb927.6.3000 | 160.8132 | 459.4005 | 42.7155 | 125.4842 | 255.1830 | 326.8226 | -0.0964 | 0.0195 |
| Tb927.2.4240 | 24.3090 | 187.2557 | 56.3069 | 111.8350 | 64.4720 | 107.2044 | -0.0890 | 0.0195 |
| Tb927.4.4570 | 69.1871 | 89.8827 | 31.0658 | 47.1116 | 92.8758 | 58.4003 | -0.0663 | 0.0195 |
| Tb927.3.4370 | 127.1546 | 109.8567 | 112.6137 | 129.8871 | 122.6321 | 88.0118 | 0.0410 | 0.0195 |

| | | | | | | | | |
|---|---|---|---|---|---|---|---|---|
| Tb927.7.540 | 850.8139 | 788.9705 | 1526.1099 | 1093.2534 | 912.9780 | 1063.8185 | 0.0448 | 0.0195 |
| Tb927.1.720 | 46.7480 | 19.9739 | 17.4745 | 15.8506 | 25.6986 | 38.3852 | 0.0794 | 0.0195 |
| Tb927.6.4260 | 80.4066 | 87.3860 | 93.1975 | 68.2458 | 109.1065 | 75.9479 | 0.0438 | 0.0189 |
| Tb927.9.15240 | 16.8293 | 24.9674 | 7.7665 | 14.0895 | 10.3696 | 21.6602 | 0.0830 | 0.0189 |
| Tb927.7.2640 | 48.6179 | 119.8436 | 87.3727 | 107.8724 | 81.6045 | 55.3844 | 0.0588 | 0.0189 |
| Tb927.9.4350 | 579.6754 | 204.7328 | 347.5492 | 401.9897 | 378.7168 | 312.2911 | 0.0526 | 0.0187 |
| Tb927.4.2480 | 448.7809 | 34.9544 | 122.3218 | 205.1776 | 176.2837 | 188.3617 | 0.0911 | 0.0187 |
| Tb927.3.2700 | 252.4393 | 39.9479 | 36.8907 | 151.0213 | 57.7092 | 100.6241 | 0.0931 | 0.0185 |
| Tb927.5.2020 | 5.6098 | 7.4902 | 3.8832 | 18.4924 | 0.4509 | 0.2742 | -0.1792 | 0.0184 |
| Tb927.10.12510 | 35.5285 | 24.9674 | 5.8248 | 5.2835 | 28.4038 | 27.9664 | 0.1028 | 0.0183 |
| Tb927.9.2030 | 1.8699 | 82.3925 | 166.9789 | 51.0743 | 67.6280 | 153.8150 | -0.1182 | 0.0178 |
| Tb927.3.4340 | 142.1140 | 37.4511 | 7.7665 | 58.9996 | 71.2348 | 70.4643 | -0.0962 | 0.0178 |
| Tb927.11.910 | 86.0163 | 119.8436 | 17.4745 | 86.7382 | 111.8116 | 9.0479 | 0.1042 | 0.0178 |
| Tb927.10.15100 | 16.8293 | 9.9870 | 102.9056 | 50.6340 | 46.8887 | 41.4012 | -0.0926 | 0.0175 |
| Tb927.9.4940 | 186.9921 | 112.3534 | 29.1242 | 89.8203 | 114.0659 | 109.3978 | 0.0686 | 0.0168 |
| Tb927.7.5320 | 1.8699 | 127.3338 | 54.3652 | 60.3205 | 60.4143 | 75.9479 | -0.1053 | 0.0167 |
| Tb927.6.1810 | 9.3496 | 29.9609 | 33.0075 | 5.2835 | 33.3631 | 29.0631 | 0.0887 | 0.0163 |
| Tb927.6.4440 | 170.1628 | 79.8957 | 163.0957 | 159.8272 | 154.6427 | 86.6409 | 0.0478 | 0.0160 |
| Tb927.10.15490 | 177.6425 | 199.7394 | 211.6361 | 240.8416 | 179.4396 | 181.2330 | -0.0303 | 0.0160 |
| Tb927.9.8815 | 130.8944 | 37.4511 | 99.0224 | 63.4025 | 115.4185 | 100.3499 | -0.0562 | 0.0160 |
| Tb927.10.6510 | 166.4229 | 57.4251 | 174.7454 | 191.9688 | 109.1065 | 114.0589 | -0.0540 | 0.0159 |
| Tb927.3.2500 | 183.2522 | 214.7198 | 1.9416 | 103.9097 | 150.1342 | 117.6232 | 0.1046 | 0.0158 |
| Tb927.1.2640 | 158.9433 | 344.5504 | 52.4236 | 157.1854 | 184.8499 | 188.6359 | 0.0638 | 0.0156 |
| Tb927.11.800 | 93.4960 | 7.4902 | 34.9491 | 73.0890 | 33.8140 | 37.8368 | -0.0816 | 0.0155 |
| Tb927.5.3910 | 72.9269 | 37.4511 | 100.9640 | 67.3652 | 109.1065 | 44.1430 | -0.0547 | 0.0154 |
| Tb927.9.15260 | 50.4879 | 29.9609 | 64.0733 | 45.3504 | 52.7498 | 51.8200 | -0.0431 | 0.0154 |
| Tb927.6.3240 | 74.7968 | 7.4902 | 48.5404 | 47.9922 | 39.6751 | 50.4491 | -0.0682 | 0.0142 |
| Tb927.10.11585 | 16.8293 | 4.9935 | 60.1901 | 15.4103 | 19.8375 | 52.0942 | -0.0850 | 0.0142 |
| Tb927.9.12320 | 5.6098 | 22.4707 | 1.9416 | 19.3730 | 7.2137 | 4.9352 | -0.0965 | 0.0139 |
| Tb927.10.4100 | 7.4797 | 9.9870 | 93.1975 | 47.1116 | 38.3225 | 19.1926 | 0.0870 | 0.0139 |
| Tb927.8.1150 | 46.7480 | 47.4381 | 34.9491 | 28.1789 | 41.9294 | 54.8360 | 0.0421 | 0.0139 |
| Tb927.9.7670 | 46.7480 | 9.9870 | 166.9789 | 73.5293 | 73.9399 | 65.8032 | 0.0734 | 0.0135 |
| Tb927.9.7960 | 56.0976 | 37.4511 | 130.0882 | 106.1112 | 62.2178 | 64.1581 | -0.0505 | 0.0135 |
| Tb927.10.15090 | 13.0894 | 27.4642 | 120.3802 | 55.0369 | 57.7092 | 41.1270 | 0.0684 | 0.0134 |
| Tb927.7.2950 | 1.8699 | 82.3925 | 42.7155 | 19.3730 | 18.4850 | 80.6089 | 0.0920 | 0.0134 |
| Tb927.3.3020 | 5.6098 | 17.4772 | 3.8832 | 0.8806 | 22.5427 | 5.2094 | -0.1020 | 0.0128 |
| Tb927.4.3610 | 14.9594 | 7.4902 | 29.1242 | 25.0968 | 17.1324 | 7.6770 | 0.0652 | 0.0128 |
| Tb927.11.4150 | 5.6098 | 87.3860 | 50.4820 | 18.0521 | 59.9635 | 57.5778 | 0.0742 | 0.0128 |
| Tb927.4.1710 | 16.8293 | 87.3860 | 17.4745 | 42.2684 | 59.0618 | 24.6762 | -0.0625 | 0.0123 |
| Tb927.11.6840 | 121.5448 | 104.8632 | 38.8323 | 124.1633 | 73.0382 | 59.7712 | 0.0453 | 0.0123 |
| Tb927.11.280 | 443.1712 | 104.8632 | 114.5553 | 258.4534 | 206.0400 | 176.8461 | 0.0493 | 0.0121 |
| Tb927.10.8720 | 80.4066 | 107.3599 | 242.7020 | 139.5736 | 130.7475 | 149.1539 | 0.0386 | 0.0118 |
| Tb927.10.2340 | 16.8293 | 74.9023 | 120.3802 | 44.4698 | 77.9976 | 81.7057 | 0.0533 | 0.0114 |
| Tb927.11.10420 | 13.0894 | 44.9414 | 13.5913 | 39.6266 | 18.9358 | 15.0799 | -0.0562 | 0.0113 |
| Tb927.4.580 | 71.0570 | 149.8045 | 66.0149 | 84.5367 | 102.3437 | 91.8503 | 0.0334 | 0.0111 |
| Tb927.11.2690 | 14.9594 | 19.9739 | 1.9416 | 2.2015 | 17.1324 | 19.1926 | -0.0768 | 0.0108 |
| Tb927.11.5620 | 48.6179 | 27.4642 | 58.2485 | 1.3209 | 82.0553 | 58.4003 | -0.0760 | 0.0108 |
| Tb927.11.3410 | 106.5855 | 12.4837 | 21.3578 | 35.6639 | 42.3802 | 68.8192 | -0.0580 | 0.0108 |
| Tb927.9.6880 | 273.0084 | 519.3223 | 137.8547 | 389.2211 | 321.9093 | 242.6493 | -0.0381 | 0.0108 |
| Tb927.9.3580 | 24.3090 | 17.4772 | 9.7081 | 7.9253 | 12.6239 | 28.7889 | 0.0555 | 0.0108 |
| Tb927.2.4670 | 1161.2207 | 411.9624 | 289.3007 | 489.6084 | 633.4489 | 791.8319 | -0.0395 | 0.0104 |
| Tb927.3.1840 | 377.7240 | 77.3990 | 289.3007 | 247.8863 | 197.9246 | 279.3895 | 0.0401 | 0.0104 |
| Tb927.3.2740 | 14.9594 | 207.2296 | 357.2573 | 178.7599 | 193.4161 | 230.8596 | -0.0580 | 0.0103 |
| Tb927.10.12830 | 209.4311 | 62.4186 | 75.7230 | 146.1781 | 95.5809 | 115.9782 | -0.0373 | 0.0101 |
| Tb927.8.890 | 3.7398 | 24.9674 | 56.3069 | 5.2835 | 22.5427 | 61.1421 | -0.0683 | 0.0097 |
| Tb927.3.4820 | 1.8699 | 19.9739 | 42.7155 | 11.0074 | 19.8375 | 36.4659 | -0.0634 | 0.0097 |
| Tb927.7.5500 | 80.4066 | 82.3925 | 234.9355 | 149.2601 | 118.1236 | 140.3802 | -0.0336 | 0.0097 |
| Tb927.3.2340 | 78.5367 | 147.3078 | 79.6062 | 95.9844 | 120.3778 | 93.2212 | -0.0263 | 0.0097 |
| Tb927.5.4270 | 1.8699 | 69.9088 | 97.0808 | 54.5966 | 59.5126 | 61.6905 | -0.0601 | 0.0096 |
| Tb927.4.5140 | 46.7480 | 24.9674 | 42.7155 | 50.1937 | 36.0683 | 26.5955 | 0.0322 | 0.0096 |
| Tb927.7.4330 | 282.3580 | 2.4967 | 1.9416 | 133.4095 | 110.0082 | 61.1421 | -0.0846 | 0.0094 |
| Tb927.11.4900 | 265.5287 | 27.4642 | 3.8832 | 120.6409 | 77.5468 | 111.5913 | -0.0592 | 0.0078 |
| Tb927.11.10930 | 110.3253 | 92.3795 | 87.3727 | 108.3127 | 77.0959 | 108.5753 | -0.0188 | 0.0078 |
| Tb927.9.10820 | 1.8699 | 97.3729 | 182.5119 | 106.5515 | 81.6045 | 83.0766 | 0.0545 | 0.0078 |
| Tb927.10.4790 | 3.7398 | 104.8632 | 1.9416 | 33.4624 | 32.0106 | 39.4819 | 0.0644 | 0.0078 |
| Tb927.8.7870 | 162.6831 | 97.3729 | 93.1975 | 106.9918 | 124.8864 | 126.9454 | -0.0193 | 0.0075 |
| Tb927.6.570 | 149.5936 | 322.0797 | 429.0970 | 328.9006 | 349.8622 | 206.4576 | 0.0250 | 0.0075 |
| Tb927.11.15070 | 158.9433 | 17.4772 | 95.1392 | 113.1559 | 76.1942 | 76.7704 | 0.0348 | 0.0071 |
| Tb927.3.1090 | 28.0488 | 4.9935 | 308.7169 | 125.0439 | 102.3437 | 127.2195 | -0.0515 | 0.0071 |
| Tb927.11.15820 | 114.0652 | 139.8176 | 46.5988 | 65.1637 | 118.5744 | 110.7687 | 0.0250 | 0.0071 |
| Tb927.4.790 | 24.3090 | 4.9935 | 104.8472 | 34.7833 | 54.1024 | 41.9495 | 0.0423 | 0.0070 |
| Tb927.10.6480 | 211.3010 | 117.3469 | 168.9206 | 203.4165 | 105.4997 | 196.3129 | -0.0197 | 0.0069 |
| Tb927.8.6520 | 13.0894 | 179.7654 | 50.4820 | 33.0222 | 100.0894 | 102.8175 | 0.0383 | 0.0063 |
| Tb927.7.4720 | 1.8699 | 14.9805 | 17.4745 | 15.4103 | 4.5085 | 13.1606 | 0.0411 | 0.0063 |
| Tb927.1.1750 | 224.3905 | 32.4576 | 7.7665 | 55.4772 | 100.0894 | 102.2692 | 0.0400 | 0.0060 |

| | | | | | | | | |
|---|---|---|---|---|---|---|---|---|
| Tb927.11.167 | 115.9351 | 94.8762 | 62.1317 | 149.2601 | 65.3737 | 62.5130 | -0.0211 | 0.0059 |
| Tb927.3.2330 | 200.0815 | 564.2637 | 60.1901 | 202.0956 | 334.0823 | 270.8899 | 0.0288 | 0.0059 |
| Tb927.8.4350 | 3.7398 | 57.4251 | 56.3069 | 47.5519 | 47.3396 | 24.9504 | -0.0332 | 0.0058 |
| Tb927.11.15220 | 11.2195 | 37.4511 | 58.2485 | 52.3951 | 20.2884 | 32.0791 | 0.0276 | 0.0058 |
| Tb927.10.2590 | 54.2277 | 52.4316 | 213.5777 | 79.6935 | 146.9782 | 98.9790 | -0.0213 | 0.0046 |
| Tb927.11.3720 | 112.1952 | 466.8908 | 161.1541 | 237.7595 | 278.1765 | 213.3121 | 0.0185 | 0.0045 |
| Tb927.10.8200 | 151.4636 | 74.9023 | 137.8547 | 95.1038 | 141.5679 | 125.8486 | 0.0119 | 0.0040 |
| Tb927.10.810 | 121.5448 | 102.3664 | 27.1826 | 57.2384 | 97.8352 | 92.6729 | 0.0176 | 0.0040 |
| Tb927.10.12520 | 11.2195 | 382.0015 | 77.6646 | 121.9618 | 205.1383 | 133.7999 | 0.0280 | 0.0040 |
| Tb927.9.9190 | 233.7401 | 302.1058 | 165.0373 | 216.1850 | 243.0099 | 244.8428 | -0.0095 | 0.0039 |
| Tb927.11.15930 | 1.8699 | 14.9805 | 27.1826 | 15.4103 | 8.1154 | 21.1119 | -0.0256 | 0.0037 |
| Tb927.5.4230 | 1.8699 | 12.4837 | 1.9416 | 4.4030 | 7.2137 | 3.8385 | 0.0283 | 0.0035 |
| Tb927.9.8400 | 1.8699 | 2.4967 | 79.6062 | 25.0968 | 38.7734 | 18.6442 | 0.0311 | 0.0035 |
| Tb927.9.1920 | 7.4797 | 104.8632 | 7.7665 | 85.4173 | 30.6580 | 0.8225 | 0.0337 | 0.0034 |
| Tb927.8.600 | 80.4066 | 2.4967 | 17.4745 | 45.7907 | 44.6345 | 12.3381 | -0.0241 | 0.0031 |
| Tb927.3.4500 | 28.0488 | 9.9870 | 155.3292 | 27.7386 | 96.9335 | 72.1093 | -0.0216 | 0.0031 |
| Tb927.11.4320 | 155.2034 | 49.9348 | 122.3218 | 151.0213 | 67.6280 | 112.6880 | -0.0123 | 0.0029 |
| Tb927.3.1990 | 2378.5390 | 1682.8042 | 2252.2741 | 2372.3114 | 2027.0366 | 1942.2914 | -0.0060 | 0.0029 |
| Tb927.10.11630 | 59.8375 | 2.4967 | 75.7230 | 57.6787 | 41.9294 | 40.8528 | -0.0174 | 0.0024 |
| Tb927.4.180 | 104.7156 | 37.4511 | 56.3069 | 66.9249 | 65.3737 | 68.5450 | -0.0087 | 0.0022 |
| Tb927.6.4910 | 18.6992 | 9.9870 | 7.7665 | 11.8880 | 9.0171 | 15.3541 | 0.0128 | 0.0022 |
| Tb927.5.4240 | 3.7398 | 9.9870 | 1.9416 | 4.8432 | 6.7628 | 3.8385 | -0.0165 | 0.0020 |
| Tb927.6.4920 | 20.5691 | 7.4902 | 7.7665 | 9.2462 | 11.2713 | 15.9024 | -0.0115 | 0.0018 |
| Tb927.5.4370 | 9.3496 | 74.9023 | 275.7094 | 168.1928 | 84.7604 | 110.4946 | -0.0132 | 0.0018 |
| Tb927.10.14620 | 3.7398 | 22.4707 | 11.6497 | 5.7238 | 13.0747 | 18.6442 | -0.0116 | 0.0016 |
| Tb927.11.13450 | 162.6831 | 167.2817 | 1240.6924 | 638.8686 | 490.5284 | 450.2036 | -0.0076 | 0.0015 |
| Tb927.10.13420 | 390.8134 | 97.3729 | 99.0224 | 280.4681 | 137.9611 | 172.4592 | -0.0068 | 0.0015 |
| Tb927.3.5090 | 18.6992 | 89.8827 | 130.0882 | 53.2757 | 96.4826 | 87.4634 | 0.0069 | 0.0015 |
| Tb927.11.9170 | 179.5124 | 202.2361 | 1050.4140 | 466.7131 | 489.6267 | 469.1220 | 0.0074 | 0.0015 |
| Tb927.9.8510 | 5.6098 | 167.2817 | 165.0373 | 101.2679 | 124.4355 | 109.6720 | 0.0091 | 0.0015 |
| Tb927.11.10870 | 14.9594 | 29.9609 | 174.7454 | 58.9996 | 77.5468 | 81.9798 | 0.0099 | 0.0015 |
| Tb927.6.2790 | 1.8699 | 17.4772 | 11.6497 | 11.8880 | 18.0341 | 1.0967 | -0.0098 | 0.0014 |
| Tb927.8.7800 | 1374.3916 | 1450.6071 | 522.2946 | 1357.8709 | 1031.1016 | 966.4846 | -0.0038 | 0.0014 |
| Tb927.9.3360 | 1.8699 | 29.9609 | 56.3069 | 19.3730 | 24.7969 | 43.3204 | 0.0076 | 0.0014 |
| Tb927.3.2100 | 93.4960 | 14.9805 | 1.9416 | 13.2089 | 52.7498 | 44.1430 | 0.0086 | 0.0014 |
| Tb927.10.4180 | 1.8699 | 37.4511 | 64.0733 | 13.2089 | 73.0382 | 16.4508 | 0.0096 | 0.0014 |
| Tb927.8.6470 | 84.1464 | 22.4707 | 73.7814 | 36.1042 | 77.5468 | 68.2708 | -0.0045 | 0.0014 |
| Tb927.11.460 | 742.3585 | 616.6953 | 586.3679 | 741.0171 | 592.8721 | 613.3407 | -0.0008 | 0.0004 |
| Tb927.7.4210 | 86.0163 | 139.8176 | 613.5505 | 219.7074 | 306.5803 | 313.6620 | -0.0002 | 0.0000 |
| Tb927.11.14830 | 61.7074 | 69.9088 | 75.7230 | 24.2162 | 73.9399 | 108.8495 | 0.0001 | 0.0000 |
