## Supplementary material for "Forward genetic analysis of anti-trypanosomal nitroaromatic drugs reveals novel genes and pathways of survival": List of all analyzable ORFs from FEX+Dox TbIEL screening

| GENE ID | FEX-Dox-R1 | FEX-Dox-R2 | FEX-Dox-R3 | TbIEL_R1_2024 | TbIEL_R2_2024 | TbIEL_R3_2024 | log2FC | -log10(pAdj) |
|---|---|---|---|---|---|---|---|---|
| Tb927.11.10590 | 2326659.3894 | 1781916.6577 | 5670334.7832 | 558.5725 | 642.6333 | 495.9940 | 12.4923 | 66.6496 |
| Tb927.5.2580 | 272070.7950 | 294629.8568 | 808628.7321 | 245.6792 | 267.5603 | 259.6748 | 10.7972 | 49.7065 |
| Tb927.7.7240 | 2999.1613 | 5347.5401 | 5627.6719 | 15.8378 | 20.3623 | 23.6068 | 7.8657 | 36.6932 |
| Tb927.8.2420 | 32664.6159 | 82815.8873 | 146786.4959 | 228.2962 | 178.3735 | 151.9374 | 8.8751 | 27.4936 |
| Tb927.1.1560 | 49051.2836 | 60177.7419 | 192386.9842 | 233.3180 | 283.4428 | 255.1544 | 8.6100 | 25.1582 |
| Tb927.7.5790 | 2659.8812 | 3806.1506 | 6192.7742 | 1.1589 | 7.7377 | 0.7534 | 10.3813 | 19.3916 |
| Tb927.11.9360 | 3409.6715 | 3412.6906 | 3680.1705 | 210.9133 | 213.8039 | 235.3146 | 3.9917 | 16.0130 |
| Tb927.2.6130 | 7079.8952 | 5582.8049 | 9723.4962 | 215.9350 | 208.1024 | 305.8839 | 4.9381 | 15.6153 |
| Tb927.5.2080 | 11168.1270 | 6925.4363 | 29203.1804 | 155.2878 | 131.1330 | 152.9419 | 6.7499 | 15.3461 |
| Tb927.2.5660 | 2401.2035 | 3161.2007 | 5375.4775 | 99.6623 | 54.9781 | 89.6556 | 5.4835 | 14.2448 |
| Tb927.11.13610 | 1619.5471 | 2309.3802 | 3213.1438 | 93.4817 | 72.0824 | 95.9340 | 4.7702 | 13.7105 |
| Tb927.7.7330 | 2101.2874 | 2897.5420 | 5954.5906 | 85.7559 | 53.7564 | 70.0670 | 5.7069 | 13.6529 |
| Tb927.11.4470 | 1105.9407 | 2057.8903 | 12240.7702 | 0.7726 | 4.0725 | 8.7898 | 10.1295 | 13.1246 |
| Tb927.2.5180 | 5102.3232 | 4023.8380 | 22991.7251 | 57.1706 | 65.5665 | 24.1091 | 7.7738 | 13.1239 |
| Tb927.11.360 | 11126.8886 | 7174.2220 | 29161.1480 | 126.7025 | 245.9762 | 177.8044 | 6.4298 | 12.9285 |
| Tb927.10.8560 | 1147.1792 | 2608.1934 | 10676.2307 | 15.4515 | 2.8507 | 14.8170 | 8.7639 | 12.3432 |
| Tb927.11.3100 | 813.5225 | 1060.0434 | 1359.0477 | 66.0553 | 57.4216 | 52.4875 | 4.1983 | 12.3139 |
| Tb927.11.1080 | 1293.3883 | 876.1583 | 2195.0256 | 46.3546 | 44.3898 | 28.8807 | 5.1890 | 12.2931 |
| Tb927.2.5440 | 2577.4043 | 3163.9049 | 6202.1148 | 123.6122 | 145.3866 | 150.6817 | 4.8299 | 11.6898 |
| Tb927.5.1910 | 3248.4666 | 3081.4271 | 4618.8942 | 136.3597 | 224.7995 | 215.7260 | 4.2457 | 11.4561 |
| Tb927.3.1690 | 2579.2787 | 2074.1154 | 4945.8129 | 108.5469 | 86.3360 | 133.8556 | 4.8665 | 11.2505 |
| Tb927.9.2800 | 71.2301 | 362.3618 | 154.1188 | 0.3863 | 0.8145 | 1.2557 | 7.8638 | 10.4830 |
| Tb927.11.10050 | 1096.5684 | 834.2433 | 4936.4724 | 25.8813 | 9.3666 | 6.7807 | 7.3541 | 10.1183 |
| Tb927.11.6240 | 1460.2167 | 1422.4051 | 2563.9767 | 65.6690 | 100.1824 | 112.2579 | 4.2898 | 9.7511 |
| Tb927.10.8990 | 2699.2452 | 2671.7419 | 2386.5065 | 205.5052 | 113.2142 | 206.9362 | 3.8832 | 9.6318 |
| Tb927.10.3480 | 903.4974 | 1383.1943 | 3091.7168 | 56.3981 | 23.6202 | 20.8443 | 5.7368 | 9.4045 |
| Tb927.6.1660 | 4157.5874 | 5281.2874 | 10835.0197 | 234.0906 | 64.3448 | 127.5772 | 5.5723 | 9.3973 |
| Tb927.4.2030 | 594.2088 | 1231.7596 | 1148.8857 | 28.9716 | 43.9825 | 59.2681 | 4.4896 | 9.0779 |
| Tb927.5.3040 | 2676.7515 | 2894.8378 | 5618.3314 | 249.9284 | 212.5821 | 211.4567 | 4.0527 | 8.8895 |
| Tb927.8.7180 | 834.1417 | 813.9619 | 3031.0034 | 23.1773 | 44.7970 | 19.8398 | 5.7356 | 8.7330 |
| Tb927.7.2670 | 1023.4638 | 1634.6842 | 3857.6407 | 82.2794 | 38.6883 | 53.2409 | 5.2240 | 8.5009 |
| Tb927.11.16210 | 959.7316 | 3512.7457 | 7902.0920 | 38.6288 | 2.4435 | 14.8170 | 7.7905 | 8.3611 |
| Tb927.11.5870 | 1045.9575 | 11166.9618 | 117195.6834 | 89.6188 | 61.0868 | 83.1261 | 9.1121 | 8.2489 |
| Tb927.2.5890 | 1203.4135 | 1961.8915 | 2830.1819 | 112.0235 | 125.8388 | 159.7226 | 3.9131 | 7.7361 |
| Tb927.10.9220 | 344.9036 | 1012.7200 | 14.0108 | 1.1589 | 1.2217 | 0.5023 | 8.9205 | 7.7361 |
| Tb927.8.1550 | 614.8281 | 903.2002 | 1924.1501 | 42.8780 | 54.5709 | 61.0261 | 4.4381 | 7.6217 |
| Tb927.11.1750 | 1471.4635 | 1019.4805 | 2110.9607 | 97.3446 | 129.0968 | 134.3579 | 3.6711 | 7.5249 |
| Tb927.7.1220 | 1255.8988 | 2009.2148 | 4418.0727 | 87.3011 | 120.5447 | 120.2942 | 4.5481 | 7.5249 |
| Tb927.6.4650 | 2762.9774 | 4179.3291 | 6477.6605 | 355.3850 | 318.0587 | 350.0839 | 3.7122 | 7.4297 |
| Tb927.4.4320 | 264.3011 | 776.1032 | 1111.5236 | 12.3612 | 8.5522 | 28.6295 | 5.4332 | 7.3025 |
| Tb927.8.6880 | 1207.1624 | 659.8229 | 3969.7271 | 34.7659 | 50.0912 | 55.2500 | 5.3786 | 7.1613 |
| Tb927.8.7760 | 1137.8068 | 1778.0064 | 1924.1501 | 180.7828 | 197.9213 | 191.8681 | 3.0838 | 6.5541 |
| Tb927.3.4240 | 373.0207 | 297.4611 | 593.1239 | 0.3863 | 7.7377 | 0.5023 | 7.2157 | 6.5541 |
| Tb927.8.5140 | 1.8745 | 1.3521 | 4.6703 | 176.5336 | 227.2430 | 150.9329 | -6.4404 | 6.5245 |
| Tb927.6.600 | 2033.8063 | 1717.1621 | 9200.4262 | 146.7895 | 98.9606 | 79.8613 | 5.3134 | 6.5245 |
| Tb927.5.3490 | 2794.8435 | 3695.2787 | 8060.8811 | 346.8867 | 324.5746 | 297.3453 | 3.9082 | 6.4170 |
| Tb927.7.630 | 952.2337 | 1675.2471 | 1284.3235 | 105.4566 | 120.9519 | 166.2522 | 3.3162 | 6.4132 |
| Tb927.9.6460 | 112.4686 | 101.4072 | 163.4593 | 9.6572 | 7.7377 | 12.3057 | 3.6480 | 6.3526 |
| Tb927.10.5470 | 1675.7814 | 4570.0849 | 8172.9675 | 252.2461 | 197.5140 | 185.5896 | 4.5039 | 6.2637 |
| Tb927.2.4930 | 236.1840 | 450.2480 | 396.9727 | 18.5418 | 32.5796 | 11.5523 | 4.1156 | 6.2600 |
| Tb927.2.2940 | 552.9704 | 832.8912 | 1279.6532 | 57.9432 | 88.7795 | 74.0852 | 3.5912 | 6.2513 |
| Tb927.6.970 | 116.2175 | 85.1821 | 126.0972 | 9.2709 | 11.4029 | 9.2920 | 3.4428 | 6.2513 |
| Tb927.6.1760 | 556.7193 | 1800.9920 | 5221.3587 | 77.2576 | 22.8057 | 42.4420 | 5.7321 | 6.0436 |
| Tb927.11.5360 | 1381.4887 | 631.4289 | 2148.3229 | 99.2760 | 33.8014 | 54.4966 | 4.4702 | 5.8812 |
| Tb927.9.17670 | 28.1171 | 41.9150 | 107.4161 | 0.3863 | 1.6290 | 0.5023 | 6.1527 | 5.7567 |
| Tb927.10.13513 | 1212.7859 | 1790.1753 | 2447.2200 | 71.0770 | 167.3779 | 166.5033 | 3.7494 | 5.7175 |
| Tb927.7.7360 | 1.8745 | 2.7042 | 9.3405 | 204.3464 | 121.7664 | 156.2067 | -5.4293 | 5.5917 |
| Tb927.4.720 | 571.7151 | 1711.7537 | 4660.9266 | 96.1857 | 55.3854 | 53.2409 | 5.0828 | 5.5917 |
| Tb927.3.3300 | 1576.4342 | 1046.5224 | 4053.7919 | 141.3814 | 132.3548 | 120.0431 | 4.0824 | 5.5532 |
| Tb927.10.4600 | 224.9371 | 569.2325 | 1097.5128 | 27.8127 | 39.9101 | 21.5977 | 4.4026 | 5.4363 |
| Tb927.10.11130 | 903.4974 | 2088.9885 | 9914.9771 | 96.5720 | 64.3448 | 122.0522 | 5.5105 | 5.4272 |
| Tb927.10.15690 | 2575.5298 | 3309.9313 | 6986.7196 | 391.3098 | 393.3991 | 352.3441 | 3.5002 | 5.3767 |
| Tb927.10.7560 | 189.3221 | 892.3834 | 331.5890 | 0.3863 | 10.9956 | 6.2784 | 6.3245 | 5.3397 |
| Tb927.8.590 | 232.4350 | 208.2228 | 509.0591 | 25.1087 | 10.9956 | 6.5295 | 4.4762 | 5.3371 |
| Tb927.3.2980 | 10911.3238 | 4990.5868 | 24602.9672 | 726.9941 | 807.1605 | 710.4643 | 4.1733 | 5.3008 |
| Tb927.11.9160 | 1188.4177 | 2110.6220 | 6954.0278 | 141.7677 | 72.0824 | 159.4715 | 4.7784 | 5.3008 |
| Tb927.6.960 | 95.5983 | 109.5198 | 186.8107 | 7.3395 | 13.0319 | 11.8034 | 3.5905 | 5.3008 |
| Tb927.6.1040 | 123.7154 | 81.1258 | 196.1512 | 10.0435 | 10.1811 | 12.8079 | 3.5813 | 5.3003 |
| Tb927.6.1050 | 104.9706 | 82.4779 | 214.8323 | 8.8846 | 9.3666 | 11.5523 | 3.7321 | 5.2192 |
| Tb927.6.660 | 382.3931 | 1101.9583 | 1293.6640 | 23.9499 | 0.8145 | 16.0727 | 6.0858 | 5.1819 |
| Tb927.9.11830 | 1351.4971 | 651.7103 | 2554.6361 | 120.5219 | 98.5534 | 104.2215 | 3.8156 | 5.1185 |
| Tb927.6.1000 | 103.0962 | 82.4779 | 158.7891 | 10.4298 | 13.4391 | 9.7943 | 3.3402 | 5.1079 |
| Tb927.6.1060 | 86.2259 | 74.3653 | 163.4593 | 9.2709 | 10.1811 | 9.0409 | 3.4864 | 5.0587 |
| Tb927.11.10500 | 114.3430 | 2366.1682 | 6033.9851 | 18.1555 | 30.9507 | 48.9716 | 6.4384 | 5.0571 |
| Tb927.7.1520 | 2995.4124 | 2352.6472 | 5300.7532 | 435.7329 | 440.6396 | 368.4168 | 3.0960 | 5.0309 |
| Tb927.10.2690 | 1047.8320 | 2163.3538 | 2283.7606 | 205.5052 | 219.9125 | 232.5521 | 3.0613 | 5.0309 |

| | | | | | | | | |
|---|---|---|---|---|---|---|---|---|
| Tb927.4.4630 | 3239.0942 | 5123.0922 | 15248.4222 | 374.3131 | 340.8644 | 562.2939 | 4.2076 | 4.9331 |
| Tb927.3.3120 | 927.8655 | 1262.8578 | 2237.0580 | 185.4183 | 90.8157 | 129.5863 | 3.4461 | 4.8870 |
| Tb927.8.4695 | 423.6315 | 789.6241 | 1840.0852 | 73.3947 | 56.6071 | 70.8204 | 3.9235 | 4.8757 |
| Tb927.5.2630 | 642.9452 | 701.7379 | 2059.5878 | 51.7626 | 35.4304 | 98.9477 | 4.1893 | 4.8404 |
| Tb927.1.305 | 759.1627 | 1425.1093 | 2722.7657 | 133.6557 | 30.9507 | 54.4966 | 4.4844 | 4.8388 |
| Tb927.11.470 | 468.6190 | 197.4060 | 2470.5713 | 25.8813 | 32.1724 | 19.5886 | 5.3346 | 4.8388 |
| Tb927.9.4530 | 1006.5935 | 2760.9803 | 4179.8891 | 76.4850 | 169.0069 | 204.1737 | 4.1426 | 4.8299 |
| Tb927.6.1030 | 103.0962 | 97.3509 | 191.4810 | 5.4080 | 13.8463 | 10.2966 | 3.7157 | 4.8089 |
| Tb927.9.11130 | 1810.7437 | 3292.3540 | 4581.5321 | 388.9921 | 385.2542 | 366.9100 | 3.0846 | 4.8053 |
| Tb927.1.345 | 749.7903 | 1500.8267 | 2484.5821 | 140.2226 | 32.9869 | 58.2636 | 4.3538 | 4.7584 |
| Tb927.9.10520 | 1859.4800 | 1849.6675 | 4852.4075 | 85.3697 | 144.1649 | 282.5282 | 4.0621 | 4.7334 |
| Tb927.11.15080 | 1623.2961 | 1349.3919 | 2493.9226 | 181.9417 | 196.6995 | 63.7886 | 3.6270 | 4.7334 |
| Tb927.6.850 | 2050.6766 | 500.2756 | 2054.9175 | 89.6188 | 131.9475 | 88.9022 | 3.8903 | 4.6729 |
| Tb927.11.4370 | 5.6234 | 1.3521 | 9.3405 | 137.5185 | 147.4228 | 101.7102 | -4.8088 | 4.6577 |
| Tb927.11.15560 | 442.3763 | 773.3990 | 1153.5560 | 100.8212 | 76.5621 | 89.1533 | 3.1493 | 4.6383 |
| Tb927.1.2420 | 1996.3168 | 2682.5587 | 8331.7566 | 173.4433 | 84.7071 | 326.4770 | 4.4751 | 4.5843 |
| Tb927.11.14190 | 1600.8024 | 2367.5203 | 3301.8789 | 320.6191 | 397.0643 | 316.1805 | 2.8132 | 4.5740 |
| Tb927.6.1010 | 99.3472 | 67.6048 | 191.4810 | 8.4983 | 10.9956 | 10.7989 | 3.5424 | 4.5680 |
| Tb927.4.3700 | 1765.7562 | 1412.9404 | 1751.3502 | 310.9619 | 330.2761 | 365.6543 | 2.2911 | 4.5643 |
| Tb927.3.1530 | 108.7196 | 493.5151 | 2152.9931 | 21.6321 | 2.0362 | 12.8079 | 6.2364 | 4.5570 |
| Tb927.10.630 | 663.5644 | 854.5247 | 1204.9289 | 69.1456 | 109.1418 | 146.9147 | 3.0633 | 4.5015 |
| Tb927.10.13900 | 879.1292 | 2560.8700 | 3007.6520 | 234.4768 | 179.1880 | 145.9101 | 3.5260 | 4.5015 |
| Tb927.9.9160 | 54.3598 | 381.2911 | 971.4156 | 15.4515 | 6.9232 | 2.2602 | 5.8381 | 4.5015 |
| Tb927.9.3030 | 498.6106 | 977.5655 | 2956.2791 | 47.1271 | 104.2548 | 65.5465 | 4.3513 | 4.5006 |
| Tb927.9.10690 | 108.7196 | 151.4348 | 340.9295 | 11.5886 | 17.1043 | 19.0864 | 3.6384 | 4.4956 |
| Tb927.10.1070 | 1164.0495 | 2512.1946 | 3563.4138 | 188.8949 | 208.9169 | 309.1487 | 3.3552 | 4.4453 |
| Tb927.10.12170 | 2376.8354 | 4164.4560 | 12436.9214 | 398.2630 | 388.1049 | 426.6804 | 3.9671 | 4.4336 |
| Tb927.4.4750 | 776.0330 | 1350.7440 | 2302.4417 | 175.3748 | 119.3229 | 68.3090 | 3.6082 | 4.4055 |
| Tb927.9.1680 | 659.8155 | 2176.8748 | 1176.9073 | 152.5838 | 91.6302 | 58.2636 | 3.7312 | 4.3748 |
| Tb927.3.1450 | 131.2133 | 501.6277 | 2157.6634 | 23.5636 | 1.2217 | 10.5477 | 6.3015 | 4.3748 |
| Tb927.7.1140 | 614.8281 | 386.6995 | 1377.7288 | 0.3863 | 7.7377 | 25.8670 | 6.1215 | 4.3599 |
| Tb927.6.980 | 82.4769 | 102.7593 | 242.8539 | 10.4298 | 15.0681 | 10.7989 | 3.5437 | 4.3111 |
| Tb927.4.4330 | 1004.7190 | 1229.0554 | 1830.7447 | 183.1005 | 234.9806 | 239.5839 | 2.6259 | 4.2724 |
| Tb927.11.14120 | 1660.7856 | 2474.3359 | 12189.3972 | 281.2177 | 131.9475 | 258.6703 | 4.6022 | 4.2250 |
| Tb927.6.3290 | 253.0542 | 2743.4030 | 3315.8897 | 95.7994 | 70.4535 | 27.8761 | 5.0234 | 4.2238 |
| Tb927.10.5860 | 714.1753 | 703.0900 | 1779.3718 | 121.6807 | 97.3317 | 131.0931 | 3.1876 | 4.2148 |
| Tb927.10.6540 | 612.9536 | 1250.6889 | 1382.3991 | 174.6022 | 120.1374 | 135.1113 | 2.9157 | 4.2064 |
| Tb927.2.100 | 116.2175 | 14.8731 | 102.7459 | 1.1589 | 3.6652 | 0.7534 | 5.4070 | 4.2047 |
| Tb927.11.6960 | 659.8155 | 1970.0040 | 2713.4252 | 174.9885 | 166.9706 | 147.6681 | 3.4471 | 4.1429 |
| Tb927.4.330 | 241.8074 | 762.5822 | 1018.1182 | 61.4198 | 20.3623 | 49.4738 | 3.9432 | 4.1216 |
| Tb927.11.14010 | 584.8365 | 987.0302 | 6940.0170 | 117.4316 | 86.7433 | 49.2227 | 5.0695 | 4.1057 |
| Tb927.3.5830 | 1816.3671 | 1760.4291 | 3367.2626 | 421.0540 | 239.4603 | 232.3010 | 2.9585 | 4.0824 |
| Tb927.10.13710 | 1120.9365 | 2710.9527 | 8635.3239 | 301.6910 | 147.8301 | 180.0646 | 4.3070 | 4.0516 |
| Tb927.5.4500 | 200.5689 | 1561.6710 | 1564.5395 | 18.9281 | 59.4578 | 62.0306 | 4.5652 | 3.9987 |
| Tb927.9.12730 | 652.3176 | 135.2096 | 770.5941 | 37.0837 | 38.2811 | 35.1591 | 3.8143 | 3.9987 |
| Tb927.6.1020 | 88.1004 | 82.4779 | 158.7891 | 4.6355 | 12.6246 | 12.0545 | 3.4722 | 3.9643 |
| Tb927.8.3720 | 35.6150 | 14.8731 | 74.7243 | 0.3863 | 2.0362 | 1.2557 | 5.0541 | 3.9643 |
| Tb927.1.1330 | 626.0749 | 315.0384 | 2442.5497 | 63.3512 | 64.7520 | 50.9806 | 4.2376 | 3.9631 |
| Tb927.10.9820 | 1.8745 | 1.3521 | 9.3405 | 127.4751 | 79.8201 | 84.8840 | -4.9500 | 3.9606 |
| Tb927.10.9330 | 1145.3047 | 3468.1265 | 6575.7361 | 277.7411 | 275.2979 | 329.7418 | 3.6632 | 3.8797 |
| Tb927.10.1990 | 944.7358 | 1066.8038 | 3199.1330 | 148.7209 | 129.5040 | 211.7078 | 3.4088 | 3.7891 |
| Tb927.10.10090 | 7.4979 | 2.7042 | 9.3405 | 173.4433 | 69.2317 | 96.1852 | -4.2469 | 3.7457 |
| Tb927.3.780 | 283.0459 | 1304.7728 | 2003.5446 | 104.2978 | 35.8376 | 66.8022 | 4.1160 | 3.7411 |
| Tb927.10.15670 | 344.9036 | 339.3761 | 1116.1938 | 37.0837 | 55.7926 | 67.8068 | 3.4806 | 3.7372 |
| Tb927.1.1660 | 1295.2628 | 1583.3046 | 1349.7072 | 276.5822 | 132.7620 | 280.7703 | 2.6151 | 3.6886 |
| Tb927.5.3860 | 337.4057 | 297.4611 | 635.1563 | 25.8813 | 71.2680 | 42.1909 | 3.1841 | 3.6604 |
| Tb927.10.1460 | 11.2469 | 20.2814 | 28.0216 | 0.3863 | 0.4072 | 0.7534 | 5.1812 | 3.6604 |
| Tb927.8.3930 | 1145.3047 | 1638.7405 | 3782.9164 | 280.4451 | 233.7589 | 268.7157 | 3.0669 | 3.6007 |
| Tb927.10.13480 | 1.8745 | 2.7042 | 4.6703 | 49.0586 | 64.3448 | 85.3863 | -4.5801 | 3.5955 |
| Tb927.9.2310 | 121.8409 | 398.8684 | 1195.5884 | 16.2241 | 21.5840 | 44.4511 | 4.3771 | 3.5789 |
| Tb927.6.3920 | 138.7112 | 466.4732 | 527.7402 | 32.8345 | 10.9956 | 39.1772 | 3.7661 | 3.5560 |
| Tb927.11.4070 | 9.3724 | 9.4647 | 9.3405 | 156.0604 | 86.7433 | 75.0897 | -3.4940 | 3.5557 |
| Tb927.10.16400 | 54.3598 | 29.7461 | 186.8107 | 6.9532 | 3.6652 | 2.0091 | 4.4087 | 3.4977 |
| Tb927.9.7710 | 7.4979 | 70.3090 | 9.3405 | 0.3863 | 0.4072 | 0.2511 | 6.4482 | 3.4943 |
| Tb927.8.2890 | 311.1630 | 3085.4833 | 6066.6770 | 122.4533 | 136.4272 | 160.4760 | 4.4955 | 3.4941 |
| Tb927.11.12160 | 89.9748 | 279.8839 | 448.3456 | 17.7693 | 18.3260 | 32.3966 | 3.5695 | 3.4941 |
| Tb927.11.15540 | 1.8745 | 5.4084 | 4.6703 | 64.5101 | 97.3317 | 54.2454 | -4.1827 | 3.4640 |
| Tb927.11.7590 | 121.8409 | 398.8684 | 289.5566 | 30.5168 | 27.2854 | 39.9307 | 3.0504 | 3.4640 |
| Tb927.7.6190 | 781.6564 | 89.2383 | 1158.2262 | 25.8813 | 33.3941 | 3.5159 | 5.0153 | 3.4437 |
| Tb927.11.6930 | 504.2340 | 908.6086 | 1756.0204 | 168.8079 | 104.2548 | 98.9477 | 3.0885 | 3.3573 |
| Tb927.7.2620 | 515.4809 | 282.5881 | 649.1671 | 43.2643 | 70.4535 | 91.4136 | 2.8141 | 3.3353 |
| Tb927.10.14400 | 33.7406 | 75.7174 | 126.0972 | 1.1589 | 8.1449 | 2.7625 | 4.2826 | 3.3275 |
| Tb927.11.720 | 1021.5893 | 2289.0987 | 3493.3598 | 336.8432 | 257.3791 | 320.1986 | 2.8945 | 3.3231 |
| Tb927.10.1350 | 1265.2712 | 1692.8243 | 5053.2290 | 285.8532 | 256.9719 | 321.2032 | 3.2117 | 3.3133 |
| Tb927.11.1910 | 1598.9279 | 2632.5311 | 5641.6827 | 401.7396 | 400.3223 | 479.4190 | 2.9448 | 3.2864 |
| Tb927.3.3180 | 590.4599 | 429.9666 | 1288.9937 | 112.0235 | 91.2230 | 123.3079 | 2.8180 | 3.2027 |
| Tb927.7.6260 | 577.3386 | 328.5594 | 1120.8641 | 49.0586 | 109.1418 | 77.0988 | 3.1031 | 3.2002 |

| | | | | | | | | |
|---|---|---|---|---|---|---|---|---|
| Tb927.9.9730 | 305.5396 | 793.6804 | 1303.0045 | 0.7726 | 35.4304 | 33.1500 | 5.1124 | 3.1990 |
| Tb927.10.11590 | 58.1088 | 9.4647 | 42.0324 | 1.9314 | 2.4435 | 1.5068 | 4.2159 | 3.1990 |
| Tb927.11.14330 | 545.4725 | 773.3990 | 2036.2365 | 132.4968 | 123.8026 | 150.4306 | 3.0414 | 3.1966 |
| Tb927.11.20060 | 89.9748 | 13.5210 | 107.4161 | 5.7943 | 2.8507 | 1.5068 | 4.3726 | 3.1593 |
| Tb927.8.4200 | 1424.6016 | 708.4984 | 1433.7720 | 256.4953 | 234.1661 | 178.0556 | 2.4142 | 3.1269 |
| Tb927.5.2850 | 3724.5835 | 5515.2001 | 11274.0249 | 1224.9194 | 943.9949 | 877.2187 | 2.7512 | 3.1249 |
| Tb927.10.14000 | 3315.9478 | 378.5869 | 2064.2581 | 101.2075 | 174.7083 | 164.7453 | 3.7077 | 3.1231 |
| Tb927.7.4440 | 71.2301 | 252.8420 | 770.5941 | 15.4515 | 0.4072 | 0.5023 | 6.0669 | 3.1001 |
| Tb927.5.2940 | 221.1881 | 182.5330 | 224.1728 | 37.0837 | 57.0144 | 31.3920 | 2.3224 | 3.0975 |
| Tb927.7.4830 | 481.7403 | 548.9510 | 1190.9181 | 123.9985 | 134.3910 | 112.7602 | 2.5777 | 3.0834 |
| Tb927.6.1200 | 138.7112 | 44.6192 | 140.1080 | 2.3177 | 10.5884 | 11.0500 | 3.7424 | 3.0819 |
| Tb927.5.520 | 1861.3545 | 3412.6906 | 3852.9704 | 667.1195 | 654.0362 | 529.1440 | 2.3020 | 3.0706 |
| Tb927.4.570 | 389.8910 | 757.1738 | 453.0159 | 40.9465 | 108.7345 | 86.1397 | 2.7640 | 3.0377 |
| Tb927.2.3370 | 129.3388 | 43.2671 | 70.0540 | 0.7726 | 0.8145 | 7.7852 | 4.6631 | 3.0377 |
| Tb927.9.8200 | 577.3386 | 554.3594 | 1942.8311 | 81.1205 | 136.8345 | 132.0976 | 3.1317 | 3.0177 |
| Tb927.5.1550 | 138.7112 | 114.9282 | 854.6589 | 18.1555 | 24.4347 | 29.6341 | 3.9314 | 3.0057 |
| Tb927.10.4050 | 408.6357 | 282.5881 | 635.1563 | 0.3863 | 25.2492 | 20.8443 | 4.8323 | 2.9752 |
| Tb927.6.1130 | 76.8535 | 209.5749 | 149.4485 | 3.0903 | 16.6971 | 16.3239 | 3.5916 | 2.9752 |
| Tb927.7.530 | 35.6150 | 93.2946 | 93.4053 | 5.4080 | 9.3666 | 11.3011 | 3.0786 | 2.9707 |
| Tb927.11.9620 | 1555.8149 | 1421.0530 | 3287.8681 | 363.8833 | 378.7383 | 411.8634 | 2.4385 | 2.9700 |
| Tb927.7.7510 | 1164.0495 | 792.3283 | 2129.6418 | 198.1658 | 227.2430 | 275.4964 | 2.5411 | 2.9561 |
| Tb927.11.4540 | 322.4098 | 285.2923 | 784.6049 | 69.5318 | 50.4984 | 83.6284 | 2.7664 | 2.9503 |
| Tb927.9.10490 | 5.6234 | 1.3521 | 9.3405 | 112.7961 | 53.3492 | 63.0352 | -4.0315 | 2.9419 |
| Tb927.11.10890 | 224.9371 | 24.3377 | 93.4053 | 10.8161 | 5.2942 | 7.2829 | 3.8734 | 2.9286 |
| Tb927.1.4830 | 4373.1521 | 6472.4841 | 12759.1698 | 1244.2338 | 1271.4203 | 1477.9365 | 2.5629 | 2.9152 |
| Tb927.11.1070 | 2886.6928 | 3819.6715 | 10559.4740 | 784.1647 | 671.9550 | 871.9449 | 2.8902 | 2.9091 |
| Tb927.9.4680 | 29.9916 | 882.9188 | 490.3780 | 1.5452 | 24.4347 | 13.3102 | 5.1592 | 2.9049 |
| Tb927.7.3030 | 1059.0788 | 642.2457 | 2012.8851 | 201.6424 | 206.4734 | 201.6624 | 2.6043 | 2.9039 |
| Tb927.11.2570 | 84.3514 | 4.0563 | 4.6703 | 0.3863 | 0.4072 | 0.5023 | 6.1731 | 2.8968 |
| Tb927.9.11490 | 176.2007 | 347.4887 | 943.3940 | 49.0586 | 58.6433 | 53.2409 | 3.1828 | 2.8966 |
| Tb927.10.8980 | 16.8703 | 12.1689 | 28.0216 | 1.1589 | 0.8145 | 1.5068 | 3.9560 | 2.8911 |
| Tb927.11.3180 | 2024.4339 | 2747.4593 | 9279.8208 | 484.7915 | 509.4640 | 608.5030 | 3.1314 | 2.8876 |
| Tb927.3.5110 | 16.8703 | 43.2671 | 163.4593 | 2.3177 | 0.8145 | 5.7761 | 4.6043 | 2.8876 |
| Tb927.11.8950 | 404.8868 | 654.4145 | 2050.2473 | 153.3564 | 72.4897 | 76.0943 | 3.3621 | 2.8789 |
| Tb927.4.2770 | 82.4769 | 32.4503 | 140.1080 | 10.4298 | 10.5884 | 7.0318 | 3.1632 | 2.8789 |
| Tb927.1.5060 | 7.4979 | 40.5629 | 14.0108 | 0.7726 | 1.2217 | 0.5023 | 4.7020 | 2.8787 |
| Tb927.9.15350 | 1.8745 | 58.1401 | 630.4861 | 1.1589 | 6.5159 | 1.5068 | 6.2343 | 2.8649 |
| Tb927.7.2990 | 1019.7149 | 697.6816 | 2255.7390 | 212.8447 | 197.5140 | 217.9862 | 2.6583 | 2.8619 |
| Tb927.7.1510 | 1.8745 | 2.7042 | 18.6811 | 187.7360 | 65.1593 | 118.2851 | -4.2733 | 2.8427 |
| Tb927.10.8610 | 682.3092 | 194.7018 | 1886.7879 | 98.1172 | 69.2317 | 51.9852 | 3.6532 | 2.8319 |
| Tb927.6.1600 | 44.9874 | 175.7725 | 2190.3553 | 20.8596 | 4.8869 | 32.8988 | 5.3574 | 2.8271 |
| Tb927.5.2880 | 1.8745 | 1.3521 | 4.6703 | 54.8529 | 47.2405 | 33.1500 | -4.3881 | 2.8214 |
| Tb927.3.2600 | 903.4974 | 1180.3799 | 3343.9113 | 148.7209 | 232.9444 | 296.8430 | 2.9982 | 2.8171 |
| Tb927.9.3340 | 2159.3962 | 3085.4833 | 8453.1835 | 598.7465 | 569.3291 | 699.1632 | 2.8743 | 2.8158 |
| Tb927.7.7190 | 290.5438 | 227.1521 | 2176.3445 | 80.3479 | 26.4710 | 12.0545 | 4.5010 | 2.7994 |
| Tb927.11.16780 | 178.0752 | 191.9976 | 172.7999 | 1.1589 | 10.1811 | 22.8534 | 3.9821 | 2.7917 |
| Tb927.6.3120 | 26.2427 | 40.5629 | 4.6703 | 220.5705 | 221.9488 | 211.2055 | -3.1080 | 2.7878 |
| Tb927.3.4510 | 46.8619 | 37.8587 | 102.7459 | 6.5669 | 5.2942 | 10.5477 | 3.0218 | 2.7855 |
| Tb927.11.16790 | 3199.7303 | 3057.0893 | 10979.7980 | 733.9473 | 776.6171 | 800.6222 | 2.8982 | 2.7796 |
| Tb927.11.13280 | 393.6399 | 544.8947 | 1363.7180 | 64.8964 | 76.5621 | 147.1658 | 2.9917 | 2.7693 |
| Tb927.6.5240 | 31.8661 | 35.1545 | 116.7567 | 6.5669 | 7.3304 | 4.7716 | 3.2632 | 2.7666 |
| Tb927.4.2460 | 183.6986 | 346.1366 | 518.3997 | 41.7191 | 73.7114 | 58.2636 | 2.5880 | 2.7572 |
| Tb927.2.5260 | 1.8745 | 1.3521 | 9.3405 | 71.8496 | 42.7608 | 56.2545 | -4.1640 | 2.7565 |
| Tb927.10.11760 | 125.5899 | 216.3354 | 210.1620 | 35.9248 | 21.5840 | 44.7022 | 2.4284 | 2.7448 |
| Tb927.2.2970 | 472.3679 | 958.6361 | 527.7402 | 153.7426 | 57.0144 | 45.9579 | 2.9337 | 2.7405 |
| Tb927.6.2720 | 1.8745 | 1.3521 | 4.6703 | 31.6756 | 44.3898 | 49.7250 | -4.2850 | 2.7045 |
| Tb927.10.2130 | 393.6399 | 209.5749 | 2279.0904 | 42.1054 | 87.9650 | 67.0534 | 3.8674 | 2.6587 |
| Tb927.8.3490 | 339.2801 | 497.5714 | 1228.2803 | 98.5035 | 92.0375 | 121.8011 | 2.7205 | 2.6556 |
| Tb927.7.710 | 1165.9240 | 2175.5227 | 2596.6685 | 424.1443 | 465.0743 | 451.0406 | 2.1467 | 2.6504 |
| Tb927.11.4790 | 358.0249 | 809.9056 | 429.6646 | 127.0888 | 102.6259 | 102.4636 | 2.2687 | 2.6285 |
| Tb927.10.6960 | 969.1040 | 958.6361 | 3124.4087 | 226.7511 | 294.0312 | 235.0635 | 2.7389 | 2.6040 |
| Tb927.6.2750 | 3554.0062 | 3914.3183 | 13632.5098 | 927.4776 | 951.3253 | 1054.7720 | 2.8461 | 2.5944 |
| Tb927.1.4910 | 11.2469 | 25.6898 | 116.7567 | 3.0903 | 1.2217 | 3.7670 | 4.1977 | 2.5944 |
| Tb927.9.4755 | 433.0039 | 283.9402 | 1200.2587 | 33.2208 | 31.7651 | 115.2715 | 3.4059 | 2.5775 |
| Tb927.9.11470 | 136.8367 | 378.5869 | 929.3832 | 45.1957 | 61.4941 | 55.7522 | 3.1478 | 2.5748 |
| Tb927.9.10790 | 52.4853 | 959.9882 | 849.9886 | 31.2893 | 59.4578 | 31.8943 | 3.9245 | 2.5688 |
| Tb927.1.4870 | 16.8703 | 12.1689 | 163.4593 | 1.1589 | 1.2217 | 4.5205 | 4.7484 | 2.5633 |
| Tb927.8.3330 | 314.9119 | 136.5617 | 284.8863 | 60.2609 | 28.5072 | 40.6841 | 2.5041 | 2.5591 |
| Tb927.11.20100 | 52.4853 | 105.4635 | 196.1512 | 1.5452 | 11.8101 | 13.3102 | 3.7164 | 2.5575 |
| Tb927.1.1100 | 134.9623 | 379.9390 | 700.5401 | 60.2609 | 41.1318 | 58.7659 | 2.9183 | 2.5559 |
| Tb927.8.6330 | 477.9913 | 717.9630 | 2428.5389 | 111.6372 | 188.9619 | 131.5954 | 3.0658 | 2.5482 |
| Tb927.2.2120 | 226.8116 | 412.3893 | 943.3940 | 66.4415 | 97.7389 | 65.2954 | 2.7813 | 2.5417 |
| Tb927.8.840 | 678.5603 | 263.6587 | 4133.1864 | 115.8864 | 110.7708 | 114.5181 | 3.8934 | 2.5393 |
| Tb927.9.13630 | 343.0291 | 534.0780 | 2185.6850 | 110.8647 | 87.1505 | 126.0704 | 3.2374 | 2.5295 |
| Tb927.11.2020 | 967.2295 | 580.0492 | 2946.9386 | 23.1773 | 7.3304 | 167.2567 | 4.5039 | 2.5254 |
| Tb927.11.16710 | 13.1213 | 8.1126 | 4.6703 | 77.2576 | 54.5709 | 68.8113 | -2.8723 | 2.5157 |
| Tb927.7.2310 | 1057.2044 | 589.5139 | 1569.2098 | 216.3213 | 244.7545 | 215.9771 | 2.2455 | 2.5151 |

| | | | | | | | | |
|---|---|---|---|---|---|---|---|---|
| Tb927.6.4270 | 7.4979 | 4.0563 | 4.6703 | 35.9248 | 58.2361 | 61.7795 | -3.2556 | 2.5147 |
| Tb927.2.2440 | 909.1208 | 1791.5274 | 1872.7771 | 375.8583 | 316.8370 | 392.7770 | 2.0742 | 2.4936 |
| Tb927.5.3340 | 18881.5951 | 28321.0053 | 90514.4473 | 4323.3358 | 6996.8839 | 6756.3170 | 2.9294 | 2.4554 |
| Tb927.7.3670 | 1021.5893 | 1722.5705 | 4824.3859 | 349.9770 | 363.6702 | 378.7134 | 2.7914 | 2.4415 |
| Tb927.7.1280 | 579.2130 | 805.8493 | 326.9187 | 119.3630 | 65.9738 | 137.8738 | 2.4080 | 2.4415 |
| Tb927.11.7250 | 157.4560 | 205.5186 | 873.3400 | 21.6321 | 57.0144 | 45.4557 | 3.3100 | 2.4377 |
| Tb927.2.5030 | 1621.4216 | 703.0900 | 2722.7657 | 262.6759 | 210.5459 | 353.5998 | 2.6082 | 2.4270 |
| Tb927.9.4850 | 341.1546 | 842.3559 | 5426.8504 | 137.5185 | 127.8751 | 192.1192 | 3.8516 | 2.4247 |
| Tb927.9.16460 | 234.3095 | 246.0815 | 191.4810 | 1.1589 | 23.2130 | 24.3602 | 3.7843 | 2.4247 |
| Tb927.10.14880 | 13.1213 | 16.2252 | 32.6919 | 2.3177 | 2.0362 | 1.7580 | 3.2859 | 2.4175 |
| Tb927.11.8250 | 311.1630 | 143.3222 | 714.5509 | 37.4699 | 35.8376 | 74.5874 | 2.9749 | 2.4030 |
| Tb927.9.4390 | 28.1171 | 5.4084 | 4.6703 | 152.5838 | 118.9157 | 115.0204 | -3.2816 | 2.4020 |
| Tb927.7.4750 | 9612.3121 | 13397.9204 | 46090.8663 | 2227.3369 | 3401.3139 | 3532.7328 | 2.9149 | 2.4008 |
| Tb927.11.8060 | 161.2049 | 289.3486 | 765.9238 | 71.8496 | 39.5028 | 53.9943 | 2.8726 | 2.3961 |
| Tb927.7.3060 | 71.2301 | 60.8443 | 42.0324 | 245.6792 | 212.1749 | 232.3010 | -1.9633 | 2.3809 |
| Tb927.3.3160 | 174.3263 | 151.4348 | 289.5566 | 28.5853 | 33.3941 | 59.5193 | 2.3286 | 2.3717 |
| Tb927.7.1620 | 59.9832 | 24.3377 | 18.6811 | 169.9667 | 230.9082 | 220.2464 | -2.5607 | 2.3683 |
| Tb927.7.1000 | 476.1169 | 1445.3908 | 4506.8078 | 199.3246 | 254.9356 | 222.0044 | 3.2476 | 2.3676 |
| Tb927.10.7205 | 157.4560 | 381.2911 | 896.6913 | 33.9933 | 76.1549 | 66.5511 | 3.0172 | 2.3651 |
| Tb927.8.6510 | 108.7196 | 106.8156 | 1116.1938 | 6.5669 | 32.9869 | 34.1545 | 4.1696 | 2.3553 |
| Tb927.3.1590 | 1732.0157 | 2224.1981 | 7612.5354 | 487.4955 | 629.6015 | 570.0792 | 2.7768 | 2.3379 |
| Tb927.7.6690 | 1.8745 | 1.3521 | 4.6703 | 37.4699 | 28.5072 | 34.4057 | -3.9585 | 2.3174 |
| Tb927.10.9560 | 2037.5552 | 1615.7549 | 3927.6947 | 629.6495 | 322.9456 | 565.5587 | 2.3190 | 2.3148 |
| Tb927.10.6440 | 118.0920 | 193.3497 | 84.0648 | 20.0870 | 0.8145 | 5.0227 | 3.9384 | 2.3078 |
| Tb927.8.2650 | 614.8281 | 819.3702 | 966.7453 | 195.8480 | 256.5646 | 249.1271 | 1.7732 | 2.3049 |
| Tb927.10.4540 | 14.9958 | 405.6288 | 509.0591 | 1.5452 | 18.7333 | 18.3329 | 4.5863 | 2.2911 |
| Tb927.10.9860 | 63.7322 | 62.1964 | 154.1188 | 19.7007 | 5.2942 | 3.7670 | 3.2735 | 2.2709 |
| Tb927.10.3210 | 3.7490 | 2.7042 | 14.0108 | 44.0368 | 62.7158 | 59.0170 | -3.2961 | 2.2667 |
| Tb927.7.4210 | 44.9874 | 68.9569 | 74.7243 | 192.7577 | 276.9269 | 287.2998 | -2.0167 | 2.2658 |
| Tb927.2.2240 | 193.0710 | 154.1390 | 42.0324 | 9.2709 | 21.5840 | 2.5114 | 3.5602 | 2.2658 |
| Tb927.11.7310 | 6504.4311 | 9789.1759 | 33723.9990 | 1569.4883 | 2481.3465 | 2706.7459 | 2.8877 | 2.2602 |
| Tb927.10.9300 | 3.7490 | 12.1689 | 23.3513 | 0.3863 | 0.8145 | 0.2511 | 4.7385 | 2.2602 |
| Tb927.10.13420 | 13.1213 | 39.2108 | 4.6703 | 246.0655 | 124.6171 | 157.9647 | -3.1260 | 2.2581 |
| Tb927.4.4070 | 292.4182 | 232.5605 | 770.5941 | 81.5068 | 59.8651 | 87.1443 | 2.4959 | 2.2554 |
| Tb927.7.7090 | 71.2301 | 934.2984 | 2138.9823 | 108.1607 | 10.1811 | 29.8852 | 4.4061 | 2.2554 |
| Tb927.11.13450 | 56.2343 | 154.1390 | 79.3945 | 560.5040 | 443.0830 | 412.3656 | -2.2770 | 2.2515 |
| Tb927.7.3500 | 89.9748 | 182.5330 | 551.0915 | 49.0586 | 12.2174 | 10.7989 | 3.5092 | 2.2493 |
| Tb927.10.7320 | 144.3346 | 204.1665 | 863.9994 | 68.3730 | 20.3623 | 13.3102 | 3.5669 | 2.2486 |
| Tb927.4.2870 | 622.3260 | 1030.2972 | 3129.0790 | 278.1274 | 184.8894 | 235.8169 | 2.7727 | 2.2343 |
| Tb927.11.13500 | 800.4012 | 1791.5274 | 3283.1978 | 271.5605 | 381.5890 | 383.7361 | 2.5011 | 2.2337 |
| Tb927.4.1890 | 217.4392 | 160.8994 | 270.8755 | 724.2901 | 694.7607 | 752.9063 | -1.7515 | 2.2320 |
| Tb927.10.9770 | 136.8367 | 200.1102 | 826.6373 | 57.1706 | 48.4622 | 34.6568 | 3.0455 | 2.2320 |
| Tb927.11.11660 | 2294.3584 | 2376.9850 | 3955.7163 | 921.6833 | 760.3272 | 761.9472 | 1.8188 | 2.2251 |
| Tb927.10.1420 | 924.1166 | 1053.2829 | 2479.9118 | 312.1207 | 325.3891 | 319.4452 | 2.2176 | 2.2250 |
| Tb927.6.480 | 54.3598 | 128.4491 | 326.9187 | 16.6104 | 25.6565 | 24.8625 | 2.9100 | 2.2170 |
| Tb927.11.11560 | 18.7448 | 8.1126 | 9.3405 | 56.3981 | 93.2592 | 79.1079 | -2.6392 | 2.1983 |
| Tb927.5.1990 | 346.7780 | 616.5558 | 1695.3070 | 92.3228 | 139.6852 | 164.2431 | 2.7429 | 2.1906 |
| Tb927.10.6530 | 136.8367 | 70.3090 | 331.5890 | 12.3612 | 19.1405 | 36.6659 | 2.9665 | 2.1906 |
| Tb927.8.3220 | 2689.8728 | 2516.2509 | 5711.7367 | 1036.0245 | 761.1417 | 727.2904 | 2.1119 | 2.1888 |
| Tb927.6.3820 | 442.3763 | 346.1366 | 649.1671 | 49.4449 | 110.7708 | 133.1022 | 2.2892 | 2.1847 |
| Tb927.7.1260 | 582.9620 | 722.0193 | 322.2484 | 129.4065 | 61.4941 | 142.8965 | 2.2881 | 2.1811 |
| Tb927.11.8090 | 163.0794 | 301.5174 | 756.5833 | 82.6656 | 48.0550 | 60.5238 | 2.6684 | 2.1549 |
| Tb927.4.740 | 399.2634 | 842.3559 | 2489.2524 | 180.0102 | 190.1836 | 162.4851 | 2.8060 | 2.1454 |
| Tb927.9.17760 | 558.5938 | 1385.8985 | 3586.7652 | 293.5789 | 220.3198 | 279.2634 | 2.8005 | 2.1446 |
| Tb927.6.450 | 50.6108 | 114.9282 | 340.9295 | 16.2241 | 24.0275 | 24.1091 | 2.9608 | 2.1425 |
| Tb927.3.2470 | 802.2757 | 1418.3488 | 5520.2557 | 73.7810 | 391.7701 | 272.9850 | 3.3889 | 2.1267 |
| Tb927.3.920 | 170.5773 | 129.8012 | 298.8971 | 55.2392 | 26.8782 | 14.8170 | 2.6223 | 2.1134 |
| Tb927.10.10200 | 155.5815 | 79.7737 | 298.8971 | 18.5418 | 36.2448 | 35.6613 | 2.5483 | 2.0936 |
| Tb927.10.3540 | 1074.0747 | 2255.2963 | 5338.1153 | 543.8936 | 437.7888 | 494.4872 | 2.5528 | 2.0811 |
| Tb927.11.12380 | 91.8493 | 62.1964 | 98.0756 | 253.0187 | 322.9456 | 286.5464 | -1.7889 | 2.0800 |
| Tb927.7.7520 | 28.1171 | 39.2108 | 23.3513 | 92.3228 | 153.9388 | 181.0692 | -2.2062 | 2.0727 |
| Tb927.9.10820 | 1.8745 | 17.5772 | 4.6703 | 93.4817 | 73.7114 | 76.0943 | -3.2260 | 2.0580 |
| Tb927.10.7750 | 65.6067 | 64.9006 | 149.4485 | 24.7224 | 14.2536 | 9.2920 | 2.5186 | 2.0487 |
| Tb927.1.5250 | 39.3640 | 16.2252 | 233.5134 | 4.2492 | 9.3666 | 8.7898 | 3.6642 | 2.0486 |
| Tb927.4.5060 | 155.5815 | 647.6540 | 593.1239 | 75.3262 | 92.8520 | 88.6511 | 2.4414 | 2.0387 |
| Tb927.5.294b | 28.1171 | 2.7042 | 9.3405 | 0.3863 | 0.8145 | 0.5023 | 4.5811 | 2.0387 |
| Tb927.11.12430 | 67.4811 | 400.2205 | 210.1620 | 5.0217 | 23.6202 | 38.6750 | 3.3309 | 2.0163 |
| Tb927.9.1390 | 7.4979 | 4.0563 | 14.0108 | 51.7626 | 73.7114 | 39.1772 | -2.8458 | 2.0126 |
| Tb927.10.11150 | 567.9662 | 498.9235 | 1345.0369 | 144.4717 | 194.2561 | 199.4021 | 2.1603 | 2.0116 |
| Tb927.6.4500 | 95.5983 | 154.1390 | 513.7294 | 13.5201 | 16.6971 | 53.9943 | 3.1691 | 2.0109 |
| Tb927.9.9230 | 16.8703 | 29.7461 | 182.1404 | 2.7040 | 9.7739 | 5.2739 | 3.6616 | 2.0067 |
| Tb927.2.4110 | 28.1171 | 56.7880 | 182.1404 | 0.3863 | 11.8101 | 1.5068 | 4.2812 | 2.0056 |
| Tb927.11.20730 | 238.0584 | 319.0947 | 340.9295 | 79.1890 | 104.6621 | 101.2079 | 1.6526 | 2.0024 |
| Tb927.1.3200 | 481.7403 | 379.9390 | 1676.6259 | 105.8429 | 177.5590 | 126.5726 | 2.6269 | 2.0018 |
| Tb927.7.5230 | 29.9916 | 70.3090 | 98.0756 | 294.3515 | 252.4922 | 344.5589 | -2.1931 | 1.9686 |
| Tb927.4.1100 | 54.3598 | 83.8300 | 252.1944 | 16.9967 | 0.4072 | 8.0364 | 3.9298 | 1.9495 |
| Tb927.10.15320 | 1.8745 | 16.2252 | 4.6703 | 53.6940 | 66.3810 | 109.4954 | -3.2329 | 1.9396 |

| | | | | | | | | |
|---|---|---|---|---|---|---|---|---|
| Tb927.10.7590 | 361.7738 | 306.9258 | 144.7783 | 86.5285 | 36.6521 | 48.4693 | 2.2513 | 1.9347 |
| Tb927.10.12540 | 918.4932 | 1575.1920 | 2428.5389 | 397.1041 | 413.7614 | 467.8667 | 1.9431 | 1.9281 |
| Tb927.8.920 | 5.6234 | 2.7042 | 32.6919 | 0.7726 | 0.4072 | 0.2511 | 4.7623 | 1.9256 |
| Tb927.7.4660 | 14.9958 | 39.2108 | 4.6703 | 168.0353 | 110.3635 | 142.3942 | -2.7471 | 1.9173 |
| Tb927.11.15375 | 54.3598 | 79.7737 | 177.4702 | 5.0217 | 0.8145 | 18.5841 | 3.6524 | 1.9160 |
| Tb927.6.400 | 172.4518 | 554.3594 | 410.9835 | 74.9399 | 107.1056 | 62.7840 | 2.2170 | 1.9136 |
| Tb927.9.8350 | 388.0165 | 328.5594 | 653.8374 | 135.2008 | 146.6084 | 110.2488 | 1.8001 | 1.8908 |
| Tb927.9.9140 | 99.3472 | 106.8156 | 18.6811 | 10.8161 | 6.1087 | 15.0682 | 2.8317 | 1.8883 |
| Tb927.5.3280 | 2371.2119 | 3115.2295 | 10825.6792 | 949.1097 | 881.2791 | 1058.2879 | 2.4969 | 1.8867 |
| Tb927.7.4700 | 461.1211 | 1164.1548 | 1260.9721 | 280.4451 | 210.1386 | 216.2283 | 2.0286 | 1.8830 |
| Tb927.2.3800 | 1.8745 | 2.7042 | 4.6703 | 66.8278 | 30.1362 | 15.5704 | -3.7365 | 1.8814 |
| Tb927.9.6510 | 99.3472 | 79.7737 | 74.7243 | 333.3666 | 215.8401 | 282.5282 | -1.7057 | 1.8676 |
| Tb927.7.2870 | 13.1213 | 4.0563 | 9.3405 | 0.3863 | 0.4072 | 0.5023 | 4.3166 | 1.8663 |
| Tb927.11.15530 | 48.7364 | 164.9557 | 130.7675 | 18.5418 | 7.7377 | 28.3784 | 2.6504 | 1.8641 |
| Tb927.11.1010 | 1.8745 | 9.4647 | 4.6703 | 39.0151 | 54.9781 | 38.6750 | -2.9746 | 1.8561 |
| Tb927.10.8660 | 5.6234 | 5.4084 | 14.0108 | 0.3863 | 0.4072 | 0.2511 | 4.5203 | 1.8501 |
| Tb927.11.960 | 97.4727 | 87.8862 | 42.0324 | 275.8097 | 252.8994 | 333.5089 | -1.8965 | 1.8464 |
| Tb927.8.2460 | 35.6150 | 37.8587 | 23.3513 | 126.3162 | 121.3591 | 107.7374 | -1.8384 | 1.8435 |
| Tb927.11.2970 | 89.9748 | 31.0982 | 74.7243 | 250.3147 | 293.2167 | 259.4237 | -2.0504 | 1.8129 |
| Tb927.11.18470 | 16.8703 | 35.1545 | 70.0540 | 3.0903 | 7.7377 | 6.7807 | 2.7509 | 1.8024 |
| Tb927.9.3680 | 984.0998 | 3326.1565 | 5907.8879 | 738.1965 | 326.6108 | 634.3700 | 2.5876 | 1.7875 |
| Tb927.5.3050 | 18.7448 | 173.0683 | 518.3997 | 18.1555 | 17.5116 | 30.8898 | 3.4067 | 1.7721 |
| Tb927.7.3180 | 277.4224 | 229.8563 | 172.7999 | 599.1328 | 689.8738 | 699.4143 | -1.5409 | 1.7698 |
| Tb927.10.13450 | 526.7277 | 1934.8495 | 4735.6509 | 403.2847 | 358.3760 | 339.7873 | 2.7071 | 1.7670 |
| Tb927.11.7460 | 142.4602 | 286.6444 | 2433.2092 | 67.9867 | 127.0606 | 70.3181 | 3.4288 | 1.7670 |
| Tb927.4.2470 | 14.9958 | 5.4084 | 14.0108 | 1.1589 | 1.2217 | 0.5023 | 3.5723 | 1.7540 |
| Tb927.8.3960 | 28.1171 | 5.4084 | 84.0648 | 5.0217 | 1.2217 | 3.2648 | 3.5816 | 1.7472 |
| Tb927.11.7510 | 136.8367 | 309.6300 | 2535.9551 | 67.6004 | 132.7620 | 76.5965 | 3.4265 | 1.7432 |
| Tb927.9.4990 | 65.6067 | 209.5749 | 499.7186 | 27.0402 | 53.7564 | 37.1682 | 2.7076 | 1.7401 |
| Tb927.8.6770 | 447.9997 | 511.0923 | 574.4429 | 192.7577 | 209.7314 | 148.4215 | 1.4756 | 1.7366 |
| Tb927.6.690 | 7.4979 | 22.9856 | 4.6703 | 63.3512 | 71.6752 | 92.4181 | -2.5801 | 1.7193 |
| Tb927.2.5270 | 24.3682 | 162.2515 | 51.3729 | 11.9749 | 15.0681 | 5.7761 | 2.8761 | 1.7081 |
| Tb927.7.7530 | 29.9916 | 44.6192 | 28.0216 | 85.3697 | 158.4185 | 180.5669 | -2.0251 | 1.7057 |
| Tb927.10.16420 | 43.1129 | 51.3797 | 144.7783 | 21.2458 | 11.8101 | 8.0364 | 2.5174 | 1.7057 |
| Tb927.10.13100 | 1.8745 | 1.3521 | 4.6703 | 16.9967 | 51.7202 | 19.3375 | -3.7364 | 1.7054 |
| Tb927.8.5290 | 7.4979 | 1.3521 | 23.3513 | 60.2609 | 74.9332 | 111.7556 | -3.1317 | 1.7014 |
| Tb927.10.5790 | 11.2469 | 12.1689 | 51.3729 | 2.7040 | 2.0362 | 3.7670 | 3.0421 | 1.7014 |
| Tb927.10.13770 | 753.5393 | 436.7270 | 1858.7663 | 275.4234 | 178.7807 | 168.5124 | 2.2890 | 1.6999 |
| Tb927.2.1895 | 16.8703 | 1.3521 | 14.0108 | 58.3295 | 68.8245 | 132.8510 | -3.0794 | 1.6974 |
| Tb927.3.1820 | 7.4979 | 90.5904 | 18.6811 | 272.3331 | 331.0905 | 340.7918 | -2.9830 | 1.6952 |
| Tb927.10.3780 | 88.1004 | 81.1258 | 84.0648 | 293.1926 | 283.8501 | 191.1146 | -1.6005 | 1.6952 |
| Tb927.7.740 | 191.1965 | 490.8109 | 3661.4894 | 205.5052 | 114.0287 | 104.7238 | 3.3543 | 1.6919 |
| Tb927.9.2560 | 3.7490 | 2.7042 | 4.6703 | 14.6789 | 64.3448 | 29.6341 | -3.3655 | 1.6904 |
| Tb927.11.13120 | 50.6108 | 77.0695 | 9.3405 | 212.8447 | 298.1037 | 276.5009 | -2.4770 | 1.6889 |
| Tb927.11.10480 | 106.8451 | 201.4623 | 46.7027 | 516.8534 | 526.1611 | 551.2439 | -2.1469 | 1.6876 |
| Tb927.9.2700 | 52.4853 | 160.8994 | 401.6430 | 19.3144 | 27.6927 | 45.4557 | 2.7217 | 1.6759 |
| Tb927.1.3830 | 972.8530 | 685.5127 | 5865.8555 | 355.7713 | 312.3573 | 372.1838 | 2.8534 | 1.6717 |
| Tb927.4.1990 | 483.6148 | 588.1618 | 1779.3718 | 225.9785 | 187.3329 | 216.4794 | 2.1753 | 1.6480 |
| Tb927.9.11510 | 221.1881 | 106.8156 | 345.5998 | 40.9465 | 32.5796 | 2.5114 | 3.1455 | 1.6454 |
| Tb927.8.1945 | 191.1965 | 224.4480 | 74.7243 | 30.9030 | 51.7202 | 16.3239 | 2.3221 | 1.6453 |
| Tb927.11.1440 | 172.4518 | 81.1258 | 210.1620 | 47.8997 | 10.1811 | 7.7852 | 2.8125 | 1.6453 |
| Tb927.9.14300 | 56.2343 | 365.0660 | 135.4377 | 1.9314 | 25.2492 | 27.3738 | 3.3529 | 1.6414 |
| Tb927.4.3800 | 101.2217 | 173.0683 | 373.6214 | 31.6756 | 49.6839 | 59.0170 | 2.1945 | 1.6301 |
| Tb927.11.690 | 401.1378 | 447.5438 | 1083.5020 | 163.0136 | 199.5503 | 131.3442 | 1.9637 | 1.6252 |
| Tb927.2.4440 | 14.9958 | 8.1126 | 56.0432 | 4.6355 | 1.6290 | 1.0045 | 3.3932 | 1.6250 |
| Tb927.7.3420 | 386.1420 | 419.1498 | 714.5509 | 127.8613 | 179.1880 | 175.2931 | 1.6508 | 1.6212 |
| Tb927.9.2350 | 9.3724 | 2.7042 | 23.3513 | 0.3863 | 0.8145 | 1.0045 | 3.8747 | 1.6109 |
| Tb927.11.1150 | 472.3679 | 762.5822 | 2956.2791 | 283.1491 | 173.8938 | 262.6885 | 2.5398 | 1.6069 |
| Tb927.8.2510 | 24.3682 | 17.5772 | 70.0540 | 0.7726 | 7.3304 | 4.0182 | 3.1703 | 1.6069 |
| Tb927.10.6300 | 384.2675 | 1151.9859 | 495.0483 | 141.7677 | 200.7720 | 174.0374 | 1.9776 | 1.6067 |
| Tb927.4.2550 | 73.1046 | 136.5617 | 42.0324 | 354.2261 | 304.6196 | 328.7373 | -1.9457 | 1.6047 |
| Tb927.7.1400 | 5.6234 | 9.4647 | 32.6919 | 60.2609 | 116.4722 | 85.1352 | -2.5968 | 1.6042 |
| Tb927.11.6850 | 1.8745 | 13.5210 | 9.3405 | 42.1054 | 87.9650 | 44.7022 | -2.8121 | 1.5973 |
| Tb927.11.10450 | 277.4224 | 603.0349 | 429.6646 | 129.4065 | 154.7533 | 131.0931 | 1.6589 | 1.5967 |
| Tb927.4.2420 | 11.2469 | 4.0563 | 9.3405 | 0.7726 | 0.4072 | 0.5023 | 3.8455 | 1.5937 |
| Tb927.4.1170 | 509.8574 | 1057.3392 | 1830.7447 | 222.1156 | 328.2398 | 291.5691 | 2.0109 | 1.5911 |
| Tb927.2.1380 | 9.3724 | 2.7042 | 32.6919 | 115.8864 | 113.6215 | 65.5465 | -2.8740 | 1.5768 |
| Tb927.1.4050 | 151.8325 | 41.9150 | 46.7027 | 384.7429 | 339.6427 | 364.3986 | -2.1674 | 1.5754 |
| Tb927.10.9100 | 11.2469 | 86.5342 | 14.0108 | 0.3863 | 4.8869 | 3.7670 | 3.6508 | 1.5683 |
| Tb927.11.7216 | 123.7154 | 62.1964 | 476.3672 | 25.4950 | 46.8332 | 31.6432 | 2.6595 | 1.5665 |
| Tb927.8.5570 | 5.6234 | 4.0563 | 23.3513 | 0.7726 | 0.8145 | 0.7534 | 3.6840 | 1.5602 |
| Tb927.7.280 | 3.7490 | 1.3521 | 4.6703 | 36.3111 | 30.1362 | 14.8170 | -3.2172 | 1.5460 |
| Tb927.10.11090 | 129.3388 | 32.4503 | 79.3945 | 343.0238 | 336.7920 | 315.1759 | -2.0489 | 1.5442 |
| Tb927.11.18330 | 11.2469 | 28.3940 | 32.6919 | 1.1589 | 6.1087 | 1.5068 | 3.0407 | 1.5392 |
| Tb927.5.2500 | 95.5983 | 174.4204 | 196.1512 | 385.1292 | 526.5684 | 548.4814 | -1.6548 | 1.5271 |
| Tb927.1.5260 | 18.7448 | 13.5210 | 112.0864 | 4.2492 | 6.5159 | 7.0318 | 2.9670 | 1.5266 |
| Tb927.3.5200 | 251.1798 | 551.6552 | 2848.8629 | 148.3346 | 228.4647 | 138.3760 | 2.8234 | 1.5162 |

| | | | | | | | | |
|---|---|---|---|---|---|---|---|---|
| Tb927.11.19130 | 1.8745 | 16.2252 | 18.6811 | 0.3863 | 0.4072 | 1.5068 | 3.9099 | 1.5001 |
| Tb927.9.1950 | 365.5228 | 214.9833 | 387.6322 | 134.0420 | 81.4491 | 96.9386 | 1.6275 | 1.4980 |
| Tb927.4.1310 | 33.7406 | 27.0419 | 18.6811 | 83.8245 | 81.0418 | 119.0386 | -1.8022 | 1.4961 |
| Tb927.10.4130 | 777.9075 | 1299.3644 | 3890.3325 | 470.8851 | 433.3091 | 385.7452 | 2.2084 | 1.4883 |
| Tb927.10.6370 | 39.3640 | 39.2108 | 74.7243 | 15.0652 | 3.2580 | 10.2966 | 2.3958 | 1.4822 |
| Tb927.2.3285 | 26.2427 | 43.2671 | 46.7027 | 6.9532 | 11.8101 | 10.5477 | 1.9718 | 1.4794 |
| Tb927.1.1920 | 194.9455 | 171.7162 | 154.1188 | 461.2279 | 413.7614 | 423.6668 | -1.3136 | 1.4793 |
| Tb927.8.1250 | 16.8703 | 4.0563 | 93.4053 | 0.7726 | 2.8507 | 5.0227 | 3.6669 | 1.4792 |
| Tb927.6.3060 | 106.8451 | 708.4984 | 368.9511 | 113.9550 | 42.7608 | 53.9943 | 2.4922 | 1.4758 |
| Tb927.10.7670 | 1529.5723 | 1947.0184 | 3040.3439 | 644.3285 | 699.6477 | 881.7392 | 1.5487 | 1.4745 |
| Tb927.10.6230 | 78.7280 | 36.5066 | 4.6703 | 282.7629 | 226.4285 | 227.5294 | -2.5801 | 1.4745 |
| Tb927.11.1590 | 125.5899 | 1250.6889 | 1914.8095 | 109.7058 | 151.4953 | 218.2374 | 2.7778 | 1.4690 |
| Tb927.11.16150 | 29.9916 | 163.6036 | 429.6646 | 5.0217 | 21.9913 | 40.9352 | 3.1878 | 1.4690 |
| Tb927.11.1130 | 3.7490 | 9.4647 | 37.3621 | 1.5452 | 2.0362 | 1.2557 | 3.2927 | 1.4684 |
| Tb927.7.2860 | 18.7448 | 2.7042 | 37.3621 | 1.9314 | 1.2217 | 2.5114 | 3.2915 | 1.4660 |
| Tb927.11.10520 | 54.3598 | 21.6335 | 46.7027 | 6.1806 | 0.8145 | 9.2920 | 2.8919 | 1.4641 |
| Tb927.8.4840 | 163.0794 | 81.1258 | 102.7459 | 23.9499 | 18.3260 | 46.2091 | 1.9691 | 1.4608 |
| Tb927.11.8240 | 35.6150 | 22.9856 | 23.3513 | 180.3965 | 105.4766 | 61.5284 | -2.0731 | 1.4585 |
| Tb927.11.370 | 1921.3377 | 3195.0031 | 6183.4337 | 861.4223 | 1033.9962 | 1231.0696 | 1.8529 | 1.4523 |
| Tb927.11.11220 | 52.4853 | 98.7030 | 350.2700 | 5.0217 | 35.4304 | 25.8670 | 2.9071 | 1.4481 |
| Tb927.10.1660 | 159.3304 | 964.0445 | 2820.8413 | 149.1072 | 202.4010 | 212.9635 | 2.8031 | 1.4470 |
| Tb927.11.3080 | 86.2259 | 275.8276 | 476.3672 | 62.9650 | 68.0100 | 54.2454 | 2.1716 | 1.4460 |
| Tb927.11.10230 | 292.4182 | 275.8276 | 1055.4804 | 47.5134 | 121.7664 | 144.9056 | 2.3646 | 1.4457 |
| Tb927.10.13000 | 999.0956 | 1718.5142 | 4002.4189 | 664.4154 | 551.0031 | 455.0588 | 2.0070 | 1.4375 |
| Tb927.5.5670 | 11.2469 | 52.7317 | 121.4269 | 2.7040 | 13.8463 | 6.2784 | 3.0007 | 1.4347 |
| Tb927.4.420 | 3.7490 | 5.4084 | 18.6811 | 0.3863 | 0.4072 | 1.0045 | 3.7794 | 1.4310 |
| Tb927.10.1300 | 48.7364 | 114.9282 | 177.4702 | 27.8127 | 31.3579 | 28.3784 | 1.9457 | 1.4225 |
| Tb927.11.9280 | 101.2217 | 71.6611 | 37.3621 | 266.5388 | 212.9894 | 223.0089 | -1.7143 | 1.4185 |
| Tb927.11.6770 | 7.4979 | 67.6048 | 4.6703 | 139.4500 | 287.5153 | 226.5248 | -2.9794 | 1.4164 |
| Tb927.3.1980 | 168.7028 | 156.8431 | 154.1188 | 410.6242 | 351.0456 | 394.2838 | -1.2675 | 1.4094 |
| Tb927.11.6290 | 46.8619 | 21.6335 | 331.5890 | 16.9967 | 18.7333 | 15.0682 | 2.9594 | 1.4072 |
| Tb927.10.6800 | 44.9874 | 124.3928 | 2124.9715 | 37.4699 | 59.4578 | 94.9295 | 3.5770 | 1.4014 |
| Tb927.11.10420 | 1.8745 | 1.3521 | 4.6703 | 34.7659 | 17.1043 | 13.8125 | -3.3177 | 1.3969 |
| Tb927.11.20240 | 223.0626 | 258.2504 | 350.2700 | 102.3663 | 13.4391 | 13.5614 | 2.6838 | 1.3939 |
| Tb927.4.4500 | 399.2634 | 1269.6183 | 3974.3973 | 363.8833 | 333.1268 | 321.7055 | 2.4685 | 1.3867 |
| Tb927.3.2070 | 532.3511 | 1740.1477 | 1900.7987 | 324.4820 | 417.0193 | 392.5259 | 1.8789 | 1.3773 |
| Tb927.9.3620 | 76.8535 | 67.6048 | 79.3945 | 194.6892 | 195.0706 | 176.0465 | -1.3445 | 1.3729 |
| Tb927.1.1175 | 123.7154 | 665.2313 | 611.8050 | 47.8997 | 118.5084 | 116.5272 | 2.3062 | 1.3713 |
| Tb927.4.760 | 1842.6097 | 3553.3086 | 12520.9862 | 1062.2921 | 1285.6739 | 1294.6071 | 2.2978 | 1.3646 |
| Tb927.3.4640 | 74.9790 | 62.1964 | 4.6703 | 320.2328 | 254.5284 | 227.7805 | -2.4626 | 1.3575 |
| Tb927.2.4460 | 43.1129 | 68.9569 | 4.6703 | 243.3615 | 164.1199 | 239.3328 | -2.4207 | 1.3552 |
| Tb927.6.3030 | 1422.7272 | 713.9068 | 7514.4598 | 530.3735 | 588.4697 | 478.9167 | 2.5938 | 1.3529 |
| Tb927.11.6270 | 69.3556 | 74.3653 | 205.4918 | 424.1443 | 348.1949 | 455.8122 | -1.8400 | 1.3473 |
| Tb927.10.3800 | 41.2385 | 10.8168 | 4.6703 | 107.7744 | 91.6302 | 110.4999 | -2.3920 | 1.3472 |
| Tb927.11.4800 | 91.8493 | 98.7030 | 60.7135 | 192.7577 | 234.9806 | 280.2680 | -1.4762 | 1.3461 |
| Tb927.2.3315 | 24.3682 | 31.0982 | 60.7135 | 7.3395 | 10.5884 | 10.7989 | 1.9667 | 1.3439 |
| Tb927.3.5160 | 2566.1574 | 2397.2664 | 3073.0358 | 1340.4195 | 1071.0555 | 978.6777 | 1.2448 | 1.3422 |
| Tb927.1.2600 | 67.4811 | 74.3653 | 51.3729 | 137.9048 | 214.6183 | 201.6624 | -1.5032 | 1.3418 |
| Tb927.7.2490 | 39.3640 | 36.5066 | 70.0540 | 0.3863 | 13.0319 | 3.0136 | 3.1455 | 1.3368 |
| Tb927.10.12940 | 103.0962 | 260.9546 | 527.7402 | 95.4131 | 50.0912 | 58.5147 | 2.1209 | 1.3246 |
| Tb927.9.10470 | 74.9790 | 22.9856 | 51.3729 | 11.5886 | 3.2580 | 0.2511 | 3.3128 | 1.3243 |
| Tb927.3.910 | 54.3598 | 152.7869 | 140.1080 | 425.6894 | 342.9007 | 361.6361 | -1.7075 | 1.3190 |
| Tb927.4.1680 | 54.3598 | 75.7174 | 88.7351 | 177.3062 | 177.1518 | 250.1316 | -1.4806 | 1.3173 |
| Tb927.11.16390 | 496.7361 | 920.7775 | 551.0915 | 276.5822 | 234.5734 | 224.2646 | 1.4227 | 1.3019 |
| Tb927.5.1160 | 624.2005 | 224.4480 | 121.4269 | 78.0302 | 43.5753 | 94.1761 | 2.1723 | 1.2985 |
| Tb927.7.7550 | 3.7490 | 1.3521 | 28.0216 | 0.7726 | 0.4072 | 0.7534 | 3.9477 | 1.2948 |
| Tb927.8.5110 | 404.8868 | 346.1366 | 350.2700 | 872.2384 | 783.1330 | 810.4165 | -1.1621 | 1.2925 |
| Tb927.9.9100 | 1.8745 | 1.3521 | 4.6703 | 23.9499 | 11.8101 | 21.3466 | -3.1233 | 1.2843 |
| Tb927.7.7130 | 74.9790 | 131.1533 | 23.3513 | 325.6408 | 293.2167 | 306.3862 | -1.9816 | 1.2826 |
| Tb927.11.10820 | 16.8703 | 37.8587 | 14.0108 | 3.0903 | 7.3304 | 2.7625 | 2.4337 | 1.2821 |
| Tb927.3.3820 | 228.6861 | 143.3222 | 368.9511 | 39.4014 | 95.7027 | 74.8386 | 1.8111 | 1.2744 |
| Tb927.11.3220 | 406.7613 | 435.3750 | 821.9670 | 190.4400 | 185.7039 | 221.2510 | 1.4728 | 1.2698 |
| Tb927.6.2470 | 1282.1415 | 1266.9141 | 3091.7168 | 700.7265 | 531.8625 | 573.8462 | 1.6411 | 1.2678 |
| Tb927.10.13690 | 24.3682 | 47.3234 | 28.0216 | 10.8161 | 7.3304 | 2.5114 | 2.2966 | 1.2678 |
| Tb927.9.1880 | 20.6192 | 14.8731 | 65.3837 | 0.7726 | 8.9594 | 2.7625 | 2.9795 | 1.2654 |
| Tb927.4.3980 | 1422.7272 | 649.0061 | 3423.3058 | 530.7598 | 402.7657 | 431.2008 | 2.0080 | 1.2626 |
| Tb927.2.4400 | 4365.6542 | 4329.4118 | 7981.4865 | 1900.9235 | 2352.2497 | 2038.9747 | 1.4057 | 1.2625 |
| Tb927.8.3690 | 80.6025 | 87.8862 | 88.7351 | 253.7912 | 234.1661 | 168.7635 | -1.3538 | 1.2619 |
| Tb927.2.5860 | 1201.5390 | 2048.4256 | 1667.2854 | 442.2998 | 690.2810 | 720.0075 | 1.4083 | 1.2619 |
| Tb927.9.9970 | 16.8703 | 1.3521 | 32.6919 | 98.5035 | 66.3810 | 157.2113 | -2.7567 | 1.2619 |
| Tb927.4.3920 | 13.1213 | 5.4084 | 14.0108 | 0.7726 | 2.0362 | 1.5068 | 2.8648 | 1.2619 |
| Tb927.11.140 | 3.7490 | 4.0563 | 14.0108 | 0.3863 | 0.4072 | 0.7534 | 3.6450 | 1.2593 |
| Tb927.10.1740 | 44.9874 | 58.1401 | 9.3405 | 124.7710 | 140.9069 | 230.0408 | -2.0889 | 1.2577 |
| Tb927.3.930 | 7.4979 | 1.3521 | 14.0108 | 0.7726 | 0.4072 | 0.2511 | 3.9175 | 1.2565 |
| Tb927.7.340 | 146.2091 | 823.4265 | 3016.9926 | 200.0972 | 189.7764 | 233.8078 | 2.6746 | 1.2523 |
| Tb927.9.12510 | 172.4518 | 147.3785 | 158.7891 | 313.6659 | 377.9238 | 462.3417 | -1.2702 | 1.2407 |
| Tb927.11.16980 | 403.0123 | 204.1665 | 224.1728 | 728.1530 | 710.6433 | 796.3529 | -1.4242 | 1.2402 |

| | | | | | | | | |
|---|---|---|---|---|---|---|---|---|
| Tb927.4.3440 | 24.3682 | 8.1126 | 46.7027 | 5.7943 | 5.2942 | 3.0136 | 2.4317 | 1.2338 |
| Tb927.7.5460 | 262.4266 | 479.9941 | 583.7834 | 114.7276 | 147.0156 | 192.3703 | 1.5425 | 1.2329 |
| Tb927.10.16060 | 1.8745 | 1.3521 | 4.6703 | 63.3512 | 3.6652 | 21.3466 | -3.6925 | 1.2326 |
| Tb927.7.7040 | 46.8619 | 8.1126 | 4.6703 | 113.1824 | 140.9069 | 90.9113 | -2.4850 | 1.2319 |
| Tb927.10.5520 | 76.8535 | 136.5617 | 37.3621 | 276.9685 | 277.3341 | 292.5737 | -1.7282 | 1.2241 |
| Tb927.9.1670 | 236.1840 | 68.9569 | 3484.0193 | 95.0269 | 130.3185 | 168.5124 | 3.2644 | 1.2241 |
| Tb927.11.2560 | 59.9832 | 93.2946 | 4.6703 | 227.5237 | 327.8326 | 305.6327 | -2.4113 | 1.2219 |
| Tb927.11.7560 | 153.7070 | 100.0551 | 37.3621 | 295.8966 | 372.2223 | 345.3123 | -1.7788 | 1.2187 |
| Tb927.10.15120 | 37.4895 | 39.2108 | 88.7351 | 6.1806 | 1.2217 | 17.5795 | 2.6980 | 1.2141 |
| Tb927.11.14250 | 367.3973 | 759.8780 | 228.8431 | 142.9266 | 95.7027 | 161.2294 | 1.7664 | 1.2123 |
| Tb927.9.6440 | 391.7654 | 1004.6074 | 695.8698 | 226.7511 | 294.4385 | 153.9465 | 1.6326 | 1.2123 |
| Tb927.11.11370 | 204.3179 | 920.7775 | 1629.9232 | 243.3615 | 182.4460 | 195.1328 | 2.1475 | 1.2092 |
| Tb927.5.4730 | 22.4937 | 40.5629 | 149.4485 | 19.7007 | 12.2174 | 7.5341 | 2.3999 | 1.2079 |
| Tb927.10.6860 | 1.8745 | 1.3521 | 4.6703 | 23.1773 | 30.1362 | 7.7852 | -3.1985 | 1.2040 |
| Tb927.10.6850 | 834.1417 | 858.5810 | 1966.1825 | 334.5254 | 396.2498 | 488.9622 | 1.5823 | 1.2025 |
| Tb927.9.3370 | 11.2469 | 82.4779 | 18.6811 | 188.1223 | 190.5909 | 180.3158 | -2.2770 | 1.1995 |
| Tb927.1.4100 | 897.8739 | 1809.1046 | 1606.5719 | 625.7866 | 545.3016 | 486.7019 | 1.3794 | 1.1984 |
| Tb927.6.990 | 5.6234 | 10.8168 | 14.0108 | 0.3863 | 1.6290 | 1.7580 | 2.9541 | 1.1897 |
| Tb927.7.2260 | 667.3134 | 907.2565 | 2503.2632 | 365.8148 | 370.1861 | 432.2054 | 1.8012 | 1.1892 |
| Tb927.6.1990 | 181.8242 | 373.1785 | 658.5077 | 132.4968 | 85.1143 | 137.6226 | 1.7666 | 1.1880 |
| Tb927.4.880 | 73.1046 | 193.3497 | 107.4161 | 409.0790 | 389.7339 | 321.2032 | -1.5747 | 1.1870 |
| Tb927.7.5390 | 376.7696 | 160.8994 | 154.1188 | 794.9808 | 625.1218 | 653.9586 | -1.5791 | 1.1821 |
| Tb927.11.6060 | 95.5983 | 63.5485 | 42.0324 | 15.0652 | 8.1449 | 28.3784 | 1.9715 | 1.1768 |
| Tb927.11.5650 | 106.8451 | 8.1126 | 4.6703 | 251.0872 | 327.8326 | 299.8566 | -2.8553 | 1.1564 |
| Tb927.7.3080 | 254.9287 | 269.0671 | 126.0972 | 69.9181 | 98.9606 | 61.0261 | 1.5099 | 1.1555 |
| Tb927.4.5160 | 11.2469 | 74.3653 | 14.0108 | 113.9550 | 230.0937 | 168.7635 | -2.3211 | 1.1530 |
| Tb927.9.6270 | 3.7490 | 4.0563 | 135.4377 | 5.0217 | 5.2942 | 2.0091 | 3.5073 | 1.1467 |
| Tb927.4.4670 | 9.3724 | 9.4647 | 14.0108 | 23.9499 | 35.8376 | 85.1352 | -2.1902 | 1.1459 |
| Tb927.7.6470 | 927.8655 | 1644.1489 | 4987.8453 | 638.1479 | 592.5421 | 724.5279 | 1.9499 | 1.1433 |
| Tb927.10.13320 | 46.8619 | 31.0982 | 32.6919 | 100.8212 | 82.6708 | 124.3124 | -1.4689 | 1.1309 |
| Tb927.10.12970 | 656.0665 | 1435.9261 | 630.4861 | 382.4252 | 247.1980 | 319.9475 | 1.5216 | 1.1292 |
| Tb927.10.11870 | 65.6067 | 8.1126 | 9.3405 | 204.7327 | 144.1649 | 107.4863 | -2.4299 | 1.1292 |
| Tb927.1.3010 | 7.4979 | 59.4922 | 4.6703 | 130.9516 | 188.5546 | 117.2806 | -2.5451 | 1.1286 |
| Tb927.1.3940 | 63.7322 | 421.8540 | 537.0807 | 42.4917 | 79.8201 | 96.9386 | 2.2180 | 1.1286 |
| Tb927.8.4060 | 61.8577 | 50.0276 | 32.6919 | 129.0202 | 124.6171 | 132.8510 | -1.3894 | 1.1283 |
| Tb927.5.5240 | 11.2469 | 14.8731 | 42.0324 | 2.7040 | 6.9232 | 3.2648 | 2.3354 | 1.1216 |
| Tb927.8.7960 | 717.9242 | 1289.8997 | 2134.3121 | 577.1143 | 365.2992 | 441.7486 | 1.5797 | 1.1201 |
| Tb927.10.14170 | 54.3598 | 98.7030 | 88.7351 | 242.2026 | 178.7807 | 204.4249 | -1.3741 | 1.1176 |
| Tb927.9.13070 | 108.7196 | 75.7174 | 28.0216 | 285.0806 | 193.0343 | 225.2692 | -1.6998 | 1.1151 |
| Tb927.5.1260 | 78.7280 | 266.3629 | 962.0750 | 73.3947 | 67.6027 | 114.0158 | 2.3520 | 1.1111 |
| Tb927.2.5850 | 9.3724 | 40.5629 | 4.6703 | 67.6004 | 110.7708 | 98.1943 | -2.2551 | 1.1060 |
| Tb927.10.13390 | 41.2385 | 43.2671 | 32.6919 | 16.2241 | 6.9232 | 2.5114 | 2.2087 | 1.1050 |
| Tb927.8.1740 | 1.8745 | 4.0563 | 42.0324 | 96.5720 | 97.3317 | 94.4272 | -2.7361 | 1.0981 |
| Tb927.5.2510 | 337.4057 | 957.2841 | 2124.9715 | 309.4167 | 315.2080 | 273.9896 | 1.9260 | 1.0970 |
| Tb927.11.16915 | 226.8116 | 101.4072 | 210.1620 | 76.0987 | 38.2811 | 65.5465 | 1.5751 | 1.0959 |
| Tb927.10.8010 | 41.2385 | 10.8168 | 112.0864 | 8.4983 | 5.2942 | 15.3193 | 2.4533 | 1.0928 |
| Tb927.10.14890 | 305.5396 | 281.2360 | 439.0051 | 139.8363 | 164.1199 | 141.3897 | 1.1976 | 1.0870 |
| Tb927.1.1630 | 43.1129 | 48.6755 | 116.7567 | 29.3579 | 11.4029 | 14.8170 | 1.8799 | 1.0852 |
| Tb927.5.1220 | 7915.9115 | 12406.8340 | 23075.7899 | 5344.2951 | 4904.4568 | 5200.2771 | 1.4899 | 1.0806 |
| Tb927.5.3290 | 1439.5974 | 853.1727 | 1153.5560 | 480.9286 | 467.9250 | 561.7917 | 1.1895 | 1.0806 |
| Tb927.10.13150 | 747.9159 | 1627.9237 | 485.7078 | 367.7462 | 250.4559 | 307.8930 | 1.6299 | 1.0794 |
| Tb927.8.5160 | 168.7028 | 94.6467 | 84.0648 | 297.0555 | 321.3167 | 277.2544 | -1.3563 | 1.0760 |
| Tb927.8.1020 | 89.9748 | 81.1258 | 112.0864 | 166.4901 | 248.8270 | 279.7657 | -1.3076 | 1.0729 |
| Tb927.2.6150 | 1.8745 | 87.8862 | 4.6703 | 3.0903 | 2.0362 | 4.2693 | 3.3552 | 1.0721 |
| Tb927.11.1810 | 307.4140 | 461.0648 | 1713.9880 | 187.3497 | 228.0574 | 223.5112 | 1.9545 | 1.0701 |
| Tb927.1.1720 | 37.4895 | 60.8443 | 32.6919 | 13.9064 | 15.4753 | 3.7670 | 2.0075 | 1.0668 |
| Tb927.10.8400 | 116.2175 | 50.0276 | 107.4161 | 33.9933 | 34.6159 | 26.8716 | 1.5083 | 1.0629 |
| Tb927.4.3510 | 3.7490 | 5.4084 | 18.6811 | 37.0837 | 51.7202 | 24.6113 | -2.2203 | 1.0620 |
| Tb927.11.16860 | 1.8745 | 77.0695 | 74.7243 | 290.8749 | 254.9356 | 379.7179 | -2.6000 | 1.0556 |
| Tb927.9.15050 | 13.1213 | 6.7605 | 56.0432 | 107.7744 | 81.8563 | 132.5999 | -2.1893 | 1.0527 |
| Tb927.10.5910 | 299.9161 | 106.8156 | 2876.8846 | 156.0604 | 169.4141 | 173.2840 | 2.7167 | 1.0526 |
| Tb927.5.1280 | 123.7154 | 50.0276 | 9.3405 | 230.6140 | 356.7470 | 248.3737 | -2.1658 | 1.0504 |
| Tb927.10.5890 | 204.3179 | 762.5822 | 1022.7885 | 229.8414 | 188.1474 | 157.7135 | 1.7870 | 1.0482 |
| Tb927.8.2000 | 256.8032 | 342.0803 | 359.6106 | 153.3564 | 135.2055 | 151.9374 | 1.1190 | 1.0472 |
| Tb927.9.7020 | 148.0836 | 1688.7681 | 826.6373 | 216.7076 | 195.0706 | 195.3840 | 2.1337 | 1.0447 |
| Tb927.10.4230 | 191.1965 | 174.4204 | 130.7675 | 344.1827 | 394.6208 | 362.3895 | -1.1407 | 1.0439 |
| Tb927.6.4470 | 35.6150 | 62.1964 | 4.6703 | 130.9516 | 175.1155 | 134.3579 | -2.0465 | 1.0308 |
| Tb927.11.6390 | 1.8745 | 71.6611 | 51.3729 | 309.4167 | 228.8719 | 181.0692 | -2.5286 | 1.0297 |
| Tb927.10.10020 | 1754.5094 | 3975.1626 | 3596.1057 | 1324.9680 | 1189.1567 | 1221.0242 | 1.3199 | 1.0286 |
| Tb927.7.2270 | 129.3388 | 235.2647 | 191.4810 | 414.1008 | 470.7757 | 409.8543 | -1.2186 | 1.0178 |
| Tb927.7.3040 | 251.1798 | 139.2659 | 149.4485 | 65.2827 | 87.9650 | 63.2863 | 1.3221 | 1.0175 |
| Tb927.4.2380 | 1628.9195 | 1857.7801 | 4137.8567 | 796.9122 | 1152.9118 | 795.8506 | 1.4724 | 1.0165 |
| Tb927.7.1960 | 9.3724 | 12.1689 | 32.6919 | 47.8997 | 62.3086 | 60.0215 | -1.7710 | 1.0103 |
| Tb927.3.5520 | 114.3430 | 156.8431 | 18.6811 | 514.9220 | 290.3660 | 349.0793 | -1.9725 | 1.0086 |
| Tb927.9.13990 | 290.5438 | 317.7426 | 294.2268 | 572.8652 | 624.7145 | 619.5530 | -1.0087 | 1.0060 |
| Tb927.8.3550 | 166.8283 | 143.3222 | 102.7459 | 265.3799 | 339.6427 | 347.8236 | -1.1956 | 1.0005 |
| Tb927.10.4510 | 324.2843 | 320.4468 | 112.0864 | 645.8736 | 707.3853 | 745.1211 | -1.4615 | 0.9950 |

| | | | | | | | | |
|---|---|---|---|---|---|---|---|---|
| Tb927.8.4340 | 93.7238 | 20.2814 | 182.1404 | 18.1555 | 28.5072 | 23.1045 | 2.0647 | 0.9914 |
| Tb927.11.2660 | 277.4224 | 283.9402 | 191.4810 | 543.1210 | 605.9812 | 492.4781 | -1.1175 | 0.9865 |
| Tb927.1.4340 | 58.1088 | 113.5761 | 186.8107 | 317.5288 | 355.1180 | 314.1714 | -1.4795 | 0.9865 |
| Tb927.10.9030 | 56.2343 | 52.7317 | 18.6811 | 8.8846 | 18.7333 | 4.5205 | 2.0250 | 0.9809 |
| Tb927.11.3400 | 412.3847 | 542.1905 | 2045.5770 | 276.5822 | 296.8819 | 276.7521 | 1.8161 | 0.9760 |
| Tb927.10.15550 | 352.4015 | 362.3618 | 214.8323 | 736.2650 | 605.1667 | 754.9154 | -1.1665 | 0.9710 |
| Tb927.4.2660 | 3.7490 | 37.8587 | 9.3405 | 57.1706 | 99.3679 | 91.4136 | -2.2228 | 0.9707 |
| Tb927.11.1220 | 4611.2106 | 2940.8091 | 5973.2717 | 1908.6492 | 2025.6388 | 1979.4555 | 1.1930 | 0.9693 |
| Tb927.7.2280 | 161.2049 | 75.7174 | 60.7135 | 360.0205 | 222.7633 | 261.6839 | -1.4921 | 0.9678 |
| Tb927.5.5410 | 1.8745 | 4.0563 | 14.0108 | 0.7726 | 0.8145 | 0.2511 | 3.3291 | 0.9610 |
| Tb927.4.900 | 97.4727 | 82.4779 | 28.0216 | 23.9499 | 20.7695 | 25.6159 | 1.5916 | 0.9606 |
| Tb927.9.10100 | 800.4012 | 717.9630 | 401.6430 | 1542.4482 | 1390.7432 | 1477.9365 | -1.1964 | 0.9539 |
| Tb927.6.910 | 209.9413 | 170.3641 | 1237.6208 | 170.3530 | 118.1012 | 84.6329 | 2.1117 | 0.9482 |
| Tb927.11.5520 | 82.4769 | 40.5629 | 140.1080 | 10.0435 | 39.5028 | 20.8443 | 1.8846 | 0.9445 |
| Tb927.9.2670 | 442.3763 | 354.2492 | 200.8215 | 99.2760 | 117.6939 | 173.7862 | 1.3569 | 0.9436 |
| Tb927.11.19450 | 13.1213 | 1.3521 | 32.6919 | 1.9314 | 2.8507 | 1.7580 | 2.7641 | 0.9436 |
| Tb927.8.6170 | 74.9790 | 150.0827 | 182.1404 | 303.6224 | 352.6746 | 352.0929 | -1.3192 | 0.9432 |
| Tb927.11.16920 | 1683.2793 | 2406.7311 | 5361.4667 | 1126.8022 | 1042.5483 | 1246.6401 | 1.4673 | 0.9420 |
| Tb927.10.9810 | 241.8074 | 251.4899 | 140.1080 | 641.6244 | 434.5309 | 432.4565 | -1.2428 | 0.9408 |
| Tb927.5.1140 | 1111.5642 | 670.6397 | 1013.4480 | 464.7045 | 347.3804 | 459.0770 | 1.1360 | 0.9371 |
| Tb927.10.16070 | 239.9329 | 293.4049 | 583.7834 | 161.8547 | 148.2373 | 126.3215 | 1.3487 | 0.9367 |
| Tb927.10.11800 | 7.4979 | 29.7461 | 18.6811 | 2.7040 | 5.7014 | 4.7716 | 2.0968 | 0.9363 |
| Tb927.11.4160 | 193.0710 | 132.5054 | 14.0108 | 456.2062 | 486.6583 | 456.5656 | -2.0273 | 0.9362 |
| Tb927.11.6870 | 61.8577 | 2.7042 | 9.3405 | 124.3848 | 187.3329 | 105.9795 | -2.4775 | 0.9297 |
| Tb927.10.3620 | 46.8619 | 58.1401 | 18.6811 | 14.2927 | 14.6608 | 4.0182 | 1.9449 | 0.9297 |
| Tb927.10.11330 | 125.5899 | 623.3163 | 219.5026 | 106.6155 | 81.4491 | 104.9749 | 1.7286 | 0.9279 |
| Tb927.11.15500 | 416.1336 | 236.6168 | 1036.7993 | 242.2026 | 140.9069 | 137.3715 | 1.6940 | 0.9263 |
| Tb927.6.1940 | 298.0417 | 1218.2386 | 1840.0852 | 326.0271 | 300.1399 | 375.9509 | 1.7423 | 0.9256 |
| Tb927.11.8700 | 3.7490 | 32.4503 | 28.0216 | 56.7843 | 98.9606 | 99.1988 | -2.0048 | 0.9256 |
| Tb927.10.2880 | 18.7448 | 154.1390 | 112.0864 | 30.9030 | 18.7333 | 23.1045 | 1.9688 | 0.9227 |
| Tb927.10.7700 | 103.0962 | 170.3641 | 74.7243 | 287.0120 | 314.3935 | 256.6612 | -1.2835 | 0.9159 |
| Tb927.4.4780 | 11.2469 | 9.4647 | 9.3405 | 2.7040 | 1.2217 | 2.5114 | 2.2206 | 0.9143 |
| Tb927.10.8120 | 223.0626 | 1892.9346 | 2755.4576 | 428.7797 | 430.4584 | 333.0066 | 2.0299 | 0.9139 |
| Tb927.11.7890 | 530.4767 | 985.6781 | 2321.1228 | 414.1008 | 403.5802 | 455.0588 | 1.5899 | 0.9138 |
| Tb927.7.6830 | 35.6150 | 4.0563 | 18.6811 | 90.3914 | 68.4172 | 70.0670 | -1.9848 | 0.9116 |
| Tb927.11.15350 | 99.3472 | 79.7737 | 130.7675 | 36.3111 | 56.1999 | 32.8988 | 1.2927 | 0.9106 |
| Tb927.7.2020 | 13.1213 | 25.6898 | 32.6919 | 54.0803 | 74.5259 | 65.0443 | -1.4806 | 0.9079 |
| Tb927.9.13110 | 88.1004 | 39.2108 | 9.3405 | 174.6022 | 152.3098 | 175.2931 | -1.8426 | 0.9058 |
| Tb927.11.780 | 303.6651 | 393.4600 | 1984.8635 | 211.2996 | 255.7501 | 239.0817 | 1.9220 | 0.9054 |
| Tb927.7.2780 | 507.9830 | 815.3140 | 1648.6043 | 334.9117 | 364.4847 | 402.8225 | 1.4281 | 0.9048 |
| Tb927.11.11360 | 176.2007 | 870.7499 | 1699.9772 | 319.0739 | 175.5228 | 217.4839 | 1.9457 | 0.9011 |
| Tb927.8.6810 | 13.1213 | 14.8731 | 37.3621 | 0.7726 | 4.4797 | 7.0318 | 2.3482 | 0.9011 |
| Tb927.2.3000 | 144.3346 | 64.9006 | 116.7567 | 307.0990 | 216.6546 | 268.9669 | -1.2885 | 0.8964 |
| Tb927.7.2010 | 14.9958 | 14.8731 | 32.6919 | 42.8780 | 65.9738 | 61.0261 | -1.5269 | 0.8935 |
| Tb927.9.16950 | 13.1213 | 18.9293 | 46.7027 | 6.1806 | 1.2217 | 8.5386 | 2.2448 | 0.8935 |
| Tb927.6.1150 | 9.3724 | 9.4647 | 65.3837 | 1.1589 | 7.7377 | 4.7716 | 2.5594 | 0.8935 |
| Tb927.7.4460 | 138.7112 | 127.0970 | 23.3513 | 358.4753 | 313.9862 | 274.2407 | -1.6890 | 0.8890 |
| Tb927.2.1720 | 69.3556 | 1.3521 | 4.6703 | 188.1223 | 171.0431 | 148.1704 | -2.7269 | 0.8890 |
| Tb927.4.2080 | 9.3724 | 6.7605 | 14.0108 | 67.9867 | 34.2086 | 15.3193 | -2.0321 | 0.8888 |
| Tb927.7.3800 | 3.7490 | 1.3521 | 14.0108 | 28.5853 | 18.3260 | 30.3875 | -2.3016 | 0.8865 |
| Tb927.10.4210 | 1.8745 | 35.1545 | 4.6703 | 100.0486 | 72.0824 | 58.5147 | -2.3886 | 0.8863 |
| Tb927.7.5090 | 112.4686 | 329.9115 | 424.9943 | 108.9332 | 93.6665 | 105.2261 | 1.4891 | 0.8831 |
| Tb927.7.3750 | 37.4895 | 5.4084 | 23.3513 | 7.7258 | 1.2217 | 0.5023 | 2.8120 | 0.8802 |
| Tb927.4.4790 | 82.4769 | 210.9270 | 238.1836 | 446.1627 | 418.2411 | 492.9803 | -1.3596 | 0.8784 |
| Tb927.10.1680 | 352.4015 | 8.1126 | 322.2484 | 38.6288 | 41.5390 | 44.9534 | 2.4445 | 0.8766 |
| Tb927.6.1080 | 48.7364 | 1.3521 | 4.6703 | 139.4500 | 92.8520 | 101.7102 | -2.5784 | 0.8760 |
| Tb927.11.950 | 59.9832 | 59.4922 | 9.3405 | 129.4065 | 155.9750 | 139.8829 | -1.6756 | 0.8705 |
| Tb927.9.760 | 1.8745 | 5.4084 | 18.6811 | 1.1589 | 1.6290 | 0.5023 | 2.8684 | 0.8663 |
| Tb927.3.2280 | 131.2133 | 36.5066 | 37.3621 | 138.2911 | 307.4703 | 228.0317 | -1.7033 | 0.8616 |
| Tb927.10.16100 | 573.5896 | 366.4180 | 242.8539 | 189.6674 | 138.0562 | 171.2749 | 1.2496 | 0.8616 |
| Tb927.8.5600 | 794.7778 | 788.2720 | 2223.0472 | 467.0222 | 466.2960 | 503.5281 | 1.4029 | 0.8522 |
| Tb927.10.10360 | 7.4979 | 1.3521 | 14.0108 | 1.1589 | 1.2217 | 0.5023 | 2.8878 | 0.8488 |
| Tb927.10.15440 | 74.9790 | 151.4348 | 88.7351 | 293.9652 | 200.7720 | 255.6566 | -1.2412 | 0.8452 |
| Tb927.11.10180 | 198.6944 | 177.1246 | 1195.5884 | 161.8547 | 118.9157 | 131.8465 | 1.9237 | 0.8436 |
| Tb927.11.11250 | 954.1082 | 265.0108 | 952.7345 | 249.9284 | 323.3529 | 183.5806 | 1.5191 | 0.8436 |
| Tb927.4.2390 | 20.6192 | 105.4635 | 168.1296 | 27.8127 | 9.3666 | 34.6568 | 2.0191 | 0.8386 |
| Tb927.10.8130 | 69.3556 | 75.7174 | 14.0108 | 20.8596 | 5.2942 | 15.5704 | 1.9573 | 0.8386 |
| Tb927.3.4470 | 11.2469 | 5.4084 | 14.0108 | 2.3177 | 2.8507 | 0.7534 | 2.3391 | 0.8377 |
| Tb927.8.520 | 11.2469 | 47.3234 | 28.0216 | 0.3863 | 6.5159 | 8.5386 | 2.4867 | 0.8347 |
| Tb927.11.10840 | 65.6067 | 182.5330 | 191.4810 | 340.3198 | 364.8919 | 406.8406 | -1.3458 | 0.8286 |
| Tb927.6.1070 | 678.5603 | 415.0935 | 205.4918 | 1041.0463 | 1222.5508 | 1048.2425 | -1.3453 | 0.8270 |
| Tb927.8.6000 | 841.6396 | 1083.0290 | 1821.4042 | 631.5810 | 406.8382 | 577.8644 | 1.2107 | 0.8257 |
| Tb927.7.2800 | 138.7112 | 205.5186 | 18.6811 | 12.7475 | 47.2405 | 28.1273 | 2.0561 | 0.8215 |
| Tb927.11.12070 | 71.2301 | 144.6743 | 140.1080 | 244.9066 | 276.1124 | 280.0169 | -1.1756 | 0.8211 |
| Tb927.7.4230 | 80.6025 | 47.3234 | 14.0108 | 183.4868 | 106.2911 | 157.9647 | -1.6216 | 0.8202 |
| Tb927.3.4330 | 24.3682 | 41.9150 | 4.6703 | 1.5452 | 7.3304 | 6.5295 | 2.2523 | 0.8187 |
| Tb927.11.13870 | 131.2133 | 77.0695 | 214.8323 | 34.3796 | 68.8245 | 53.9943 | 1.4131 | 0.8163 |

| | | | | | | | | |
|---|---|---|---|---|---|---|---|---|
| Tb927.5.2130 | 1820.1160 | 1330.4626 | 4376.0403 | 844.8120 | 1064.5396 | 956.5778 | 1.3918 | 0.8156 |
| Tb927.8.1620 | 11.2469 | 6.7605 | 23.3513 | 2.3177 | 1.6290 | 4.7716 | 2.1387 | 0.8156 |
| Tb927.8.3560 | 168.7028 | 94.6467 | 51.3729 | 270.0153 | 265.1168 | 273.4873 | -1.3442 | 0.8156 |
| Tb927.1.5150 | 185.5731 | 297.4611 | 971.4156 | 174.2159 | 158.8257 | 130.3397 | 1.6444 | 0.8115 |
| Tb927.10.1490 | 1190.2922 | 962.6924 | 1284.3235 | 568.2297 | 609.6464 | 639.3927 | 0.9184 | 0.8100 |
| Tb927.10.7500 | 369.2717 | 658.4708 | 2148.3229 | 381.6526 | 298.5109 | 316.1805 | 1.6698 | 0.8091 |
| Tb927.2.5650 | 93.7238 | 48.6755 | 107.4161 | 11.9749 | 41.1318 | 30.3875 | 1.5684 | 0.8091 |
| Tb927.6.4680 | 200.5689 | 447.5438 | 186.8107 | 762.9189 | 627.1580 | 622.8178 | -1.2626 | 0.8070 |
| Tb927.7.5040 | 136.8367 | 55.4359 | 60.7135 | 205.5052 | 197.9213 | 224.7669 | -1.3028 | 0.8070 |
| Tb927.1.2200 | 103.0962 | 6.7605 | 18.6811 | 166.4901 | 185.7039 | 209.6987 | -2.1146 | 0.8070 |
| Tb927.11.5350 | 3.7490 | 2.7042 | 9.3405 | 0.7726 | 0.8145 | 0.2511 | 3.0119 | 0.8070 |
| Tb927.10.10240 | 9.3724 | 1.3521 | 18.6811 | 1.1589 | 2.0362 | 1.2557 | 2.6134 | 0.8060 |
| Tb927.1.4380 | 1.8745 | 39.2108 | 4.6703 | 81.5068 | 111.1780 | 50.9806 | -2.3410 | 0.8041 |
| Tb927.3.3680 | 78.7280 | 28.3940 | 4.6703 | 149.8798 | 193.0343 | 100.9567 | -1.9528 | 0.7993 |
| Tb927.1.1270 | 187.4476 | 185.2372 | 163.4593 | 48.6723 | 111.1780 | 74.0852 | 1.1993 | 0.7977 |
| Tb927.11.11450 | 11.2469 | 48.6755 | 238.1836 | 1.5452 | 16.6971 | 28.6295 | 2.6513 | 0.7971 |
| Tb927.10.14150 | 292.4182 | 823.4265 | 4.6703 | 46.3546 | 45.6115 | 89.6556 | 2.6280 | 0.7965 |
| Tb927.8.4910 | 69.3556 | 125.7449 | 140.1080 | 234.0906 | 224.3922 | 278.5100 | -1.1468 | 0.7951 |
| Tb927.3.3550 | 7.4979 | 2.7042 | 4.6703 | 1.1589 | 0.4072 | 0.2511 | 3.0588 | 0.7951 |
| Tb927.8.7700 | 1.8745 | 6.7605 | 14.0108 | 0.3863 | 1.2217 | 1.5068 | 2.7376 | 0.7932 |
| Tb927.11.20300 | 5.6234 | 70.3090 | 32.6919 | 2.7040 | 7.3304 | 12.8079 | 2.2538 | 0.7890 |
| Tb927.11.4390 | 63.7322 | 1.3521 | 56.0432 | 205.1190 | 163.7127 | 202.6669 | -2.2571 | 0.7834 |
| Tb927.9.12690 | 284.9203 | 336.6719 | 2386.5065 | 210.9133 | 237.8313 | 329.9930 | 1.9468 | 0.7769 |
| Tb927.7.2150 | 358.0249 | 827.4828 | 2932.9278 | 421.4403 | 364.0774 | 429.1918 | 1.7595 | 0.7762 |
| Tb927.10.2890 | 138.7112 | 214.9833 | 261.5350 | 471.6577 | 387.2904 | 420.4020 | -1.0637 | 0.7762 |
| Tb927.11.700 | 129.3388 | 242.0252 | 289.5566 | 465.4771 | 435.3454 | 556.7689 | -1.1478 | 0.7748 |
| Tb927.2.3440 | 22.4937 | 35.1545 | 70.0540 | 149.8798 | 109.5490 | 76.3454 | -1.4424 | 0.7748 |
| Tb927.7.5250 | 76.8535 | 100.0551 | 4.6703 | 261.1307 | 204.0300 | 233.3055 | -1.9138 | 0.7739 |
| Tb927.8.7000 | 1.8745 | 325.8552 | 537.0807 | 29.7442 | 46.8332 | 57.5102 | 2.6862 | 0.7722 |
| Tb927.7.1870 | 116.2175 | 169.0120 | 32.6919 | 269.6291 | 345.3441 | 290.3134 | -1.4878 | 0.7719 |
| Tb927.4.5210 | 1.8745 | 4.0563 | 256.8647 | 10.8161 | 8.5522 | 12.0545 | 3.0456 | 0.7688 |
| Tb927.10.10140 | 97.4727 | 177.1246 | 28.0216 | 360.7930 | 307.8776 | 246.8669 | -1.5751 | 0.7679 |
| Tb927.8.870 | 108.7196 | 13.5210 | 23.3513 | 161.4684 | 153.1243 | 211.9589 | -1.8408 | 0.7675 |
| Tb927.8.6038 | 534.2256 | 139.2659 | 513.7294 | 64.5101 | 162.4909 | 169.2658 | 1.5799 | 0.7675 |
| Tb927.5.1530 | 26.2427 | 6.7605 | 60.7135 | 86.1422 | 103.4403 | 112.2579 | -1.7611 | 0.7675 |
| Tb927.10.13780 | 161.2049 | 209.5749 | 415.6538 | 126.3162 | 116.4722 | 80.3636 | 1.2738 | 0.7675 |
| Tb927.7.4150 | 502.3595 | 450.2480 | 1727.9988 | 410.2379 | 279.7776 | 237.5748 | 1.5278 | 0.7642 |
| Tb927.2.3750 | 1.8745 | 54.0838 | 9.3405 | 92.7091 | 145.7939 | 81.6193 | -2.2468 | 0.7641 |
| Tb927.8.2400 | 356.1504 | 327.2073 | 308.2376 | 206.6641 | 154.3460 | 159.4715 | 0.9315 | 0.7603 |
| Tb927.3.1220 | 314.9119 | 922.1296 | 737.9022 | 230.2277 | 322.1311 | 271.4782 | 1.2611 | 0.7576 |
| Tb927.11.7860 | 236.1840 | 396.1642 | 238.1836 | 658.2348 | 603.9450 | 528.8928 | -1.0357 | 0.7553 |
| Tb927.6.430 | 221.1881 | 435.3750 | 658.5077 | 198.5521 | 194.6633 | 159.2203 | 1.2466 | 0.7553 |
| Tb927.4.3530 | 61.8577 | 79.7737 | 14.0108 | 192.3714 | 150.6808 | 118.7874 | -1.5289 | 0.7519 |
| Tb927.11.3950 | 365.5228 | 228.5042 | 56.0432 | 560.1177 | 735.0780 | 631.3564 | -1.5582 | 0.7497 |
| Tb927.5.720 | 129.3388 | 51.3797 | 56.0432 | 187.7360 | 162.8982 | 232.5521 | -1.2909 | 0.7487 |
| Tb927.4.660 | 354.2759 | 811.2577 | 1709.3178 | 380.1074 | 351.0456 | 316.9339 | 1.4531 | 0.7486 |
| Tb927.10.13820 | 511.7319 | 201.4623 | 1601.9016 | 198.9383 | 257.3791 | 257.6657 | 1.6935 | 0.7420 |
| Tb927.3.340 | 7.4979 | 39.2108 | 18.6811 | 0.3863 | 1.2217 | 9.0409 | 2.6097 | 0.7382 |
| Tb927.9.1400 | 54.3598 | 82.4779 | 154.1188 | 42.4917 | 44.3898 | 27.6250 | 1.3241 | 0.7376 |
| Tb927.6.5070 | 3.7490 | 2.7042 | 9.3405 | 25.1087 | 19.5478 | 10.7989 | -2.0111 | 0.7370 |
| Tb927.3.1210 | 108.7196 | 232.5605 | 1088.1722 | 123.2259 | 144.5721 | 133.3533 | 1.8277 | 0.7349 |
| Tb927.3.620 | 103.0962 | 94.6467 | 4.6703 | 210.1407 | 311.1355 | 246.6157 | -1.8987 | 0.7348 |
| Tb927.11.2360 | 279.2969 | 367.7701 | 873.3400 | 179.6239 | 227.2430 | 209.4476 | 1.2969 | 0.7330 |
| Tb927.3.4560 | 931.6145 | 1368.3213 | 4296.6458 | 734.7199 | 768.0649 | 863.6574 | 1.4776 | 0.7294 |
| Tb927.10.14990 | 3.7490 | 1.3521 | 18.6811 | 60.2609 | 18.7333 | 19.5886 | -2.2769 | 0.7285 |
| Tb927.11.16615 | 794.7778 | 1051.9308 | 2900.2359 | 581.7498 | 568.9219 | 685.8529 | 1.3681 | 0.7264 |
| Tb927.10.14930 | 157.4560 | 834.2433 | 392.3024 | 151.4249 | 172.6721 | 174.5397 | 1.4746 | 0.7258 |
| Tb927.7.5110 | 89.9748 | 78.4216 | 4.6703 | 207.0504 | 205.6589 | 203.9226 | -1.8028 | 0.7165 |
| Tb927.9.15070 | 101.2217 | 36.5066 | 182.1404 | 325.2545 | 270.0037 | 257.1635 | -1.4372 | 0.7155 |
| Tb927.10.9060 | 776.0330 | 220.3917 | 284.8863 | 1120.6216 | 1027.0730 | 1093.4470 | -1.3370 | 0.7121 |
| Tb927.5.2690 | 433.0039 | 323.1510 | 298.8971 | 825.1113 | 603.5377 | 614.0280 | -0.9506 | 0.7121 |
| Tb927.6.3570 | 251.1798 | 110.8719 | 51.3729 | 369.6777 | 395.8426 | 350.0839 | -1.4196 | 0.7121 |
| Tb927.3.1370 | 7.4979 | 4.0563 | 42.0324 | 0.3863 | 1.6290 | 6.0273 | 2.6377 | 0.7104 |
| Tb927.3.3890 | 142.4602 | 342.0803 | 410.9835 | 677.5492 | 632.8594 | 724.7790 | -1.1894 | 0.7083 |
| Tb927.5.1880 | 125.5899 | 129.8012 | 625.8158 | 88.8463 | 104.6621 | 95.1806 | 1.5998 | 0.7076 |
| Tb927.3.2330 | 106.8451 | 77.0695 | 154.1188 | 177.3062 | 301.7689 | 248.1226 | -1.1228 | 0.7031 |
| Tb927.10.13440 | 243.6819 | 40.5629 | 23.3513 | 312.8933 | 364.4847 | 434.9679 | -1.8435 | 0.7021 |
| Tb927.9.3540 | 41.2385 | 8.1126 | 60.7135 | 76.4850 | 131.1330 | 125.0658 | -1.6434 | 0.7004 |
| Tb927.10.13330 | 1343.9992 | 562.4720 | 2834.8521 | 539.6444 | 551.8176 | 681.8348 | 1.4171 | 0.6961 |
| Tb927.3.1090 | 69.3556 | 32.4503 | 14.0108 | 109.7058 | 92.4447 | 116.5272 | -1.4212 | 0.6958 |
| Tb927.11.16180 | 209.9413 | 202.8144 | 102.7459 | 444.6175 | 372.2223 | 291.3180 | -1.0919 | 0.6909 |
| Tb927.8.4330 | 221.1881 | 223.0959 | 172.7999 | 397.1041 | 478.5134 | 314.9248 | -0.9424 | 0.6905 |
| Tb927.2.3265 | 16.8703 | 29.7461 | 42.0324 | 9.2709 | 13.4391 | 10.5477 | 1.3758 | 0.6905 |
| Tb927.10.4640 | 80.6025 | 39.2108 | 88.7351 | 244.9066 | 105.4766 | 151.1840 | -1.2838 | 0.6840 |
| Tb927.8.5240 | 39.3640 | 64.9006 | 28.0216 | 131.7242 | 108.7345 | 76.5965 | -1.2256 | 0.6812 |
| Tb927.4.4720 | 783.5309 | 892.3834 | 1984.8635 | 574.0240 | 492.7670 | 581.8826 | 1.1483 | 0.6778 |
| Tb927.10.7675 | 1420.8527 | 1561.6710 | 1144.2154 | 2820.2890 | 2327.4077 | 2305.1791 | -0.8517 | 0.6774 |

| | | | | | | | | |
|---|---|---|---|---|---|---|---|---|
| Tb927.8.1570 | 3.7490 | 1.3521 | 32.6919 | 49.8312 | 61.0868 | 38.4238 | -2.1601 | 0.6761 |
| Tb927.5.1750 | 176.2007 | 116.2803 | 79.3945 | 33.2208 | 65.1593 | 63.0352 | 1.2140 | 0.6753 |
| Tb927.11.11110 | 95.5983 | 12.1689 | 4.6703 | 144.4717 | 131.5403 | 182.8271 | -2.0029 | 0.6733 |
| Tb927.10.2630 | 279.2969 | 1242.5763 | 1905.4690 | 404.4436 | 353.4890 | 451.0406 | 1.5018 | 0.6732 |
| Tb927.9.12140 | 89.9748 | 55.4359 | 284.8863 | 33.9933 | 40.3173 | 69.8159 | 1.5584 | 0.6709 |
| Tb927.7.2580 | 356.1504 | 623.3163 | 382.9619 | 205.1190 | 206.4734 | 272.7339 | 0.9961 | 0.6707 |
| Tb927.9.6470 | 41.2385 | 39.2108 | 4.6703 | 86.9148 | 92.0375 | 76.0943 | -1.5170 | 0.6705 |
| Tb927.5.3630 | 140.5857 | 45.9713 | 93.4053 | 212.4584 | 228.4647 | 200.1555 | -1.1994 | 0.6665 |
| Tb927.5.530 | 217.4392 | 333.9677 | 1134.8749 | 208.9818 | 193.0343 | 205.6805 | 1.4672 | 0.6663 |
| Tb927.10.3770 | 48.7364 | 132.5054 | 4.6703 | 244.5203 | 218.6908 | 226.2737 | -1.8622 | 0.6658 |
| Tb927.5.3990 | 20.6192 | 39.2108 | 70.0540 | 3.4766 | 24.8420 | 2.5114 | 2.0616 | 0.6656 |
| Tb927.11.5260 | 88.1004 | 2.7042 | 9.3405 | 149.8798 | 177.5590 | 129.8374 | -2.1730 | 0.6647 |
| Tb927.8.4010 | 78.7280 | 54.0838 | 51.3729 | 124.3848 | 116.4722 | 128.5817 | -0.9935 | 0.6640 |
| Tb927.7.4270 | 1.8745 | 62.1964 | 4.6703 | 140.6088 | 67.6027 | 132.0976 | -2.2583 | 0.6635 |
| Tb927.10.11750 | 433.0039 | 242.0252 | 186.8107 | 584.4538 | 587.6552 | 630.3518 | -1.0590 | 0.6627 |
| Tb927.11.1760 | 28.1171 | 21.6335 | 51.3729 | 19.7007 | 2.4435 | 2.5114 | 2.0170 | 0.6618 |
| Tb927.11.14850 | 798.5267 | 630.0768 | 284.8863 | 1325.3543 | 1106.4859 | 1309.6752 | -1.1226 | 0.6612 |
| Tb927.9.2120 | 84.3514 | 52.7317 | 144.7783 | 234.8631 | 238.6458 | 156.4578 | -1.1860 | 0.6609 |
| Tb927.8.3470 | 89.9748 | 41.9150 | 4.6703 | 135.5871 | 178.3735 | 147.6681 | -1.7238 | 0.6609 |
| Tb927.7.1830 | 146.2091 | 174.4204 | 51.3729 | 244.1340 | 346.9731 | 291.5691 | -1.2277 | 0.6566 |
| Tb927.10.10280 | 35.6150 | 1.3521 | 70.0540 | 1.1589 | 13.8463 | 2.7625 | 2.5680 | 0.6553 |
| Tb927.10.290 | 174.3263 | 194.7018 | 121.4269 | 261.5170 | 375.8875 | 320.1986 | -0.9549 | 0.6542 |
| Tb927.10.10790 | 43.1129 | 39.2108 | 14.0108 | 3.4766 | 16.2898 | 0.5023 | 2.2773 | 0.6536 |
| Tb927.11.8290 | 176.2007 | 51.3797 | 9.3405 | 257.6541 | 244.3473 | 334.5134 | -1.8032 | 0.6532 |
| Tb927.3.3020 | 99.3472 | 25.6898 | 9.3405 | 0.7726 | 20.3623 | 4.7716 | 2.3934 | 0.6509 |
| Tb927.7.5100 | 123.7154 | 152.7869 | 457.6862 | 64.1238 | 78.1911 | 132.3488 | 1.4069 | 0.6502 |
| Tb927.10.16040 | 125.5899 | 125.7449 | 116.7567 | 217.4802 | 198.7358 | 259.9260 | -0.8747 | 0.6490 |
| Tb927.9.2140 | 43.1129 | 55.4359 | 88.7351 | 194.6892 | 91.6302 | 131.8465 | -1.1849 | 0.6490 |
| Tb927.5.1730 | 13.1213 | 14.8731 | 9.3405 | 0.7726 | 0.8145 | 6.2784 | 2.2386 | 0.6490 |
| Tb927.1.2570 | 44.9874 | 18.9293 | 79.3945 | 88.8463 | 175.1155 | 102.7147 | -1.3994 | 0.6470 |
| Tb927.8.3790 | 63.7322 | 50.0276 | 23.3513 | 25.1087 | 0.8145 | 4.0182 | 2.2098 | 0.6460 |
| Tb927.9.9090 | 187.4476 | 101.4072 | 74.7243 | 331.4351 | 207.6952 | 269.4691 | -1.1417 | 0.6450 |
| Tb927.3.2700 | 37.4895 | 1.3521 | 32.6919 | 132.4968 | 52.1274 | 92.1670 | -1.9836 | 0.6445 |
| Tb927.5.590 | 403.0123 | 243.3773 | 308.2376 | 645.1010 | 559.9625 | 571.3348 | -0.8962 | 0.6413 |
| Tb927.7.1290 | 155.5815 | 125.7449 | 9.3405 | 17.7693 | 33.8014 | 33.4011 | 1.7902 | 0.6378 |
| Tb927.8.8030 | 22.4937 | 20.2814 | 32.6919 | 4.2492 | 10.5884 | 12.0545 | 1.4524 | 0.6378 |
| Tb927.1.1700 | 80.6025 | 133.8575 | 28.0216 | 180.3965 | 220.7270 | 210.7033 | -1.3070 | 0.6364 |
| Tb927.7.6850 | 35.6150 | 1.3521 | 18.6811 | 74.9399 | 57.0144 | 73.0806 | -1.8970 | 0.6357 |
| Tb927.1.3310 | 303.6651 | 97.3509 | 560.4321 | 864.8989 | 838.5184 | 784.0472 | -1.3792 | 0.6350 |
| Tb927.9.8620 | 76.8535 | 45.9713 | 4.6703 | 120.1356 | 147.8301 | 135.6135 | -1.6234 | 0.6350 |
| Tb927.9.6880 | 163.0794 | 128.4491 | 163.4593 | 341.4786 | 290.7732 | 222.2555 | -0.9134 | 0.6334 |
| Tb927.11.14870 | 168.7028 | 313.6863 | 196.1512 | 458.5239 | 404.3947 | 458.8258 | -0.9567 | 0.6332 |
| Tb927.8.1490 | 28.1171 | 37.8587 | 4.6703 | 1.5452 | 10.9956 | 5.7761 | 1.9969 | 0.6319 |
| Tb927.11.12760 | 59.9832 | 21.6335 | 9.3405 | 83.0519 | 80.6346 | 93.9249 | -1.4585 | 0.6316 |
| Tb927.11.1020 | 29.9916 | 297.4611 | 1905.4690 | 103.9115 | 188.9619 | 193.8771 | 2.1951 | 0.6297 |
| Tb927.11.11550 | 20.6192 | 6.7605 | 46.7027 | 47.1271 | 82.6708 | 74.3363 | -1.5512 | 0.6280 |
| Tb927.3.1440 | 663.5644 | 845.0601 | 2988.9710 | 737.0376 | 373.4441 | 555.5133 | 1.4309 | 0.6271 |
| Tb927.6.3580 | 129.3388 | 141.9701 | 23.3513 | 296.2829 | 207.2879 | 293.8293 | -1.4146 | 0.6271 |
| Tb927.8.4550 | 69.3556 | 18.9293 | 28.0216 | 1.5452 | 10.5884 | 18.5841 | 1.9212 | 0.6245 |
| Tb927.5.2370 | 13.1213 | 1.3521 | 79.3945 | 150.2661 | 107.1056 | 133.8556 | -2.1247 | 0.6242 |
| Tb927.10.2360 | 69.3556 | 58.1401 | 4.6703 | 101.9800 | 131.1330 | 184.0828 | -1.6198 | 0.6186 |
| Tb927.9.9860 | 1.8745 | 25.6898 | 116.7567 | 12.3612 | 6.1087 | 12.3057 | 2.1932 | 0.6186 |
| Tb927.3.800 | 133.0878 | 67.6048 | 14.0108 | 222.5019 | 197.1068 | 194.8817 | -1.4929 | 0.6186 |
| Tb927.11.12190 | 178.0752 | 113.5761 | 135.4377 | 99.6623 | 54.9781 | 44.4511 | 1.1023 | 0.6179 |
| Tb927.4.1660 | 119.9665 | 132.5054 | 42.0324 | 34.3796 | 41.9463 | 52.7386 | 1.2109 | 0.6160 |
| Tb927.7.7100 | 4725.5536 | 6645.5524 | 15678.0868 | 3882.5812 | 3982.4532 | 4165.3449 | 1.1686 | 0.6128 |
| Tb927.7.7270 | 185.5731 | 200.1102 | 191.4810 | 285.4669 | 331.9050 | 417.8906 | -0.8427 | 0.6079 |
| Tb927.10.3650 | 228.6861 | 78.4216 | 51.3729 | 399.0356 | 235.3879 | 286.5464 | -1.3500 | 0.6077 |
| Tb927.3.3280 | 95.5983 | 39.2108 | 56.0432 | 135.2008 | 122.9881 | 146.1613 | -1.0812 | 0.6040 |
| Tb927.9.10930 | 106.8451 | 114.9282 | 9.3405 | 217.8665 | 249.2342 | 225.0180 | -1.5576 | 0.6025 |
| Tb927.7.7230 | 134.9623 | 317.7426 | 761.2535 | 175.7611 | 168.1924 | 124.5636 | 1.3675 | 0.6025 |
| Tb927.3.5000 | 61.8577 | 316.3905 | 219.5026 | 84.2108 | 43.9825 | 97.9431 | 1.4019 | 0.6017 |
| Tb927.10.7150 | 166.8283 | 237.9689 | 154.1188 | 304.3950 | 345.7514 | 379.7179 | -0.8742 | 0.6002 |
| Tb927.11.14480 | 88.1004 | 93.2946 | 79.3945 | 139.4500 | 149.4591 | 196.8908 | -0.8913 | 0.6002 |
| Tb927.10.5980 | 39.3640 | 32.4503 | 46.7027 | 69.9181 | 84.2998 | 74.3363 | -0.9721 | 0.5978 |
| Tb927.10.5150 | 221.1881 | 112.2240 | 126.0972 | 315.2110 | 298.5109 | 284.0350 | -0.9621 | 0.5977 |
| Tb927.11.5000 | 356.1504 | 654.4145 | 2223.0472 | 502.9470 | 349.0093 | 338.0293 | 1.4397 | 0.5954 |
| Tb927.6.4200 | 256.8032 | 148.7306 | 1723.3286 | 214.0036 | 220.7270 | 211.2055 | 1.7168 | 0.5953 |
| Tb927.6.510 | 59.9832 | 116.2803 | 242.8539 | 55.2392 | 68.0100 | 51.4829 | 1.2450 | 0.5953 |
| Tb927.9.11520 | 41.2385 | 9.4647 | 42.0324 | 84.9834 | 52.5347 | 101.4590 | -1.4043 | 0.5944 |
| Tb927.11.16950 | 3.7490 | 59.4922 | 32.6919 | 117.4316 | 111.1780 | 79.3590 | -1.6744 | 0.5938 |
| Tb927.8.2540 | 215.5647 | 94.6467 | 42.0324 | 263.0622 | 304.6196 | 302.8702 | -1.2909 | 0.5908 |
| Tb927.7.4760 | 101.2217 | 214.9833 | 28.0216 | 324.4820 | 359.5977 | 250.6339 | -1.4223 | 0.5907 |
| Tb927.11.11080 | 119.9665 | 156.8431 | 144.7783 | 252.2461 | 239.0531 | 247.8714 | -0.8104 | 0.5907 |
| Tb927.11.16340 | 193.0710 | 309.6300 | 845.3184 | 207.0504 | 185.7039 | 161.9828 | 1.2747 | 0.5899 |
| Tb927.8.4110 | 88.1004 | 59.4922 | 37.3621 | 127.8613 | 118.9157 | 135.3624 | -1.0217 | 0.5898 |
| Tb927.11.11730 | 7.4979 | 1.3521 | 23.3513 | 47.8997 | 21.1768 | 33.4011 | -1.8445 | 0.5883 |

| | | | | | | | | |
|---|---|---|---|---|---|---|---|---|
| Tb927.2.2160 | 28.1171 | 152.7869 | 149.4485 | 249.5421 | 277.7414 | 309.3998 | -1.3474 | 0.5871 |
| Tb927.11.2030 | 99.3472 | 71.6611 | 32.6919 | 153.3564 | 132.3548 | 156.9601 | -1.0916 | 0.5871 |
| Tb927.9.11820 | 133.0878 | 596.2744 | 93.4053 | 98.1172 | 63.9375 | 125.5681 | 1.5227 | 0.5871 |
| Tb927.3.4370 | 65.6067 | 48.6755 | 23.3513 | 113.9550 | 110.7708 | 80.6147 | -1.1127 | 0.5871 |
| Tb927.10.1020 | 159.3304 | 116.2803 | 350.2700 | 104.2978 | 46.4260 | 109.4954 | 1.2542 | 0.5868 |
| Tb927.11.11790 | 3.7490 | 58.1401 | 74.7243 | 112.7961 | 189.3691 | 140.3851 | -1.7162 | 0.5865 |
| Tb927.11.930 | 67.4811 | 62.1964 | 4.6703 | 132.8831 | 150.2736 | 116.5272 | -1.5324 | 0.5857 |
| Tb927.9.9290 | 61.8577 | 1.3521 | 14.0108 | 61.4198 | 108.7345 | 144.1522 | -2.0143 | 0.5852 |
| Tb927.3.2860 | 61.8577 | 136.5617 | 46.7027 | 161.0821 | 197.1068 | 185.8408 | -1.1260 | 0.5847 |
| Tb927.10.2940 | 52.4853 | 91.9425 | 23.3513 | 139.8363 | 117.2867 | 135.6135 | -1.1884 | 0.5847 |
| Tb927.6.1870 | 73.1046 | 120.3366 | 410.9835 | 52.9215 | 110.7708 | 52.4875 | 1.4714 | 0.5827 |
| Tb927.11.155 | 63.7322 | 292.0528 | 37.3621 | 409.0790 | 354.7108 | 370.9282 | -1.5144 | 0.5795 |
| Tb927.4.5335 | 43.1129 | 44.6192 | 9.3405 | 42.8780 | 87.5578 | 146.6635 | -1.4673 | 0.5788 |
| Tb927.4.320 | 288.6693 | 342.0803 | 2311.7822 | 250.7009 | 355.5253 | 355.6088 | 1.6103 | 0.5785 |
| Tb927.6.2090 | 101.2217 | 133.8575 | 18.6811 | 277.3548 | 221.5415 | 173.0328 | -1.3799 | 0.5768 |
| Tb927.1.2640 | 121.8409 | 51.3797 | 37.3621 | 137.9048 | 166.9706 | 172.7817 | -1.1629 | 0.5768 |
| Tb927.6.880 | 24000.7886 | 27739.6040 | 40047.5406 | 17924.9243 | 16778.1049 | 17347.4836 | 0.8183 | 0.5767 |
| Tb927.8.4980 | 26.2427 | 20.2814 | 23.3513 | 47.8997 | 50.4984 | 44.2000 | -1.0340 | 0.5766 |
| Tb927.11.9180 | 298.0417 | 136.5617 | 93.4053 | 403.2847 | 362.4484 | 380.7225 | -1.1096 | 0.5754 |
| Tb927.7.6540 | 13.1213 | 17.5772 | 14.0108 | 1.1589 | 2.4435 | 8.7898 | 1.8389 | 0.5754 |
| Tb927.4.2290 | 140.5857 | 166.3078 | 4.6703 | 390.9235 | 344.5296 | 328.7373 | -1.7567 | 0.5745 |
| Tb927.10.13760 | 33.7406 | 45.9713 | 4.6703 | 8.1120 | 4.4797 | 14.3148 | 1.6930 | 0.5733 |
| Tb927.11.10340 | 58.1088 | 32.4503 | 42.0324 | 17.7693 | 0.8145 | 18.0818 | 1.8509 | 0.5712 |
| Tb927.3.4320 | 44.9874 | 4.0563 | 4.6703 | 1.5452 | 6.5159 | 4.5205 | 2.1244 | 0.5709 |
| Tb927.8.2850 | 221.1881 | 667.9355 | 298.8971 | 218.6390 | 167.7851 | 164.9965 | 1.1110 | 0.5701 |
| Tb927.11.10040 | 286.7948 | 270.4192 | 462.3564 | 741.2868 | 525.7539 | 611.2655 | -0.8884 | 0.5701 |
| Tb927.4.480 | 388.0165 | 362.3618 | 28.0216 | 706.9071 | 774.1736 | 859.1369 | -1.5811 | 0.5697 |
| Tb927.8.4850 | 33.7406 | 200.1102 | 42.0324 | 271.1742 | 242.3110 | 245.8623 | -1.4427 | 0.5660 |
| Tb927.1.560 | 78.7280 | 95.9988 | 116.7567 | 156.8329 | 151.9025 | 237.0726 | -0.9163 | 0.5653 |
| Tb927.4.3470 | 73.1046 | 50.0276 | 93.4053 | 173.0570 | 113.2142 | 131.0931 | -0.9693 | 0.5653 |
| Tb927.8.6140 | 69.3556 | 77.0695 | 924.7129 | 132.1105 | 72.8969 | 93.6738 | 1.8356 | 0.5653 |
| Tb927.10.1340 | 335.5312 | 335.3198 | 205.4918 | 472.4303 | 544.8944 | 561.2894 | -0.8421 | 0.5650 |
| Tb927.11.7270 | 208.0668 | 186.5893 | 116.7567 | 70.6907 | 110.3635 | 88.3999 | 0.9345 | 0.5647 |
| Tb927.8.5000 | 33.7406 | 17.5772 | 4.6703 | 47.1271 | 56.1999 | 46.7113 | -1.3472 | 0.5627 |
| Tb927.11.1690 | 3763.9475 | 4597.1268 | 8906.1994 | 3169.8797 | 2956.6019 | 2690.4220 | 0.9692 | 0.5620 |
| Tb927.11.11590 | 215.5647 | 4.0563 | 4.6703 | 412.9419 | 358.7832 | 319.1941 | -2.2732 | 0.5617 |
| Tb927.8.1700 | 226.8116 | 75.7174 | 32.6919 | 244.9066 | 397.4715 | 254.1498 | -1.4062 | 0.5612 |
| Tb927.7.2105 | 89.9748 | 108.1677 | 37.3621 | 95.7994 | 231.3154 | 224.7669 | -1.2064 | 0.5607 |
| Tb927.8.4970 | 31.8661 | 18.9293 | 14.0108 | 54.8529 | 48.8695 | 41.6886 | -1.1261 | 0.5607 |
| Tb927.11.15930 | 1.8745 | 1.3521 | 9.3405 | 13.5201 | 7.3304 | 19.3375 | -2.0038 | 0.5551 |
| Tb927.6.4450 | 71.2301 | 22.9856 | 14.0108 | 18.5418 | 0.4072 | 6.0273 | 2.1306 | 0.5546 |
| Tb927.11.8430 | 43.1129 | 33.8024 | 93.4053 | 27.4265 | 18.3260 | 28.1273 | 1.1621 | 0.5531 |
| Tb927.5.2820 | 1.8745 | 1.3521 | 28.0216 | 0.7726 | 0.8145 | 3.2648 | 2.5258 | 0.5531 |
| Tb927.7.4770 | 84.3514 | 41.9150 | 23.3513 | 108.5469 | 98.5534 | 132.0976 | -1.1515 | 0.5520 |
| Tb927.7.510 | 204.3179 | 170.3641 | 149.4485 | 359.6342 | 375.8875 | 227.5294 | -0.8729 | 0.5520 |
| Tb927.11.7180 | 1006.5935 | 984.3260 | 3647.4786 | 839.0176 | 779.8750 | 801.6267 | 1.2183 | 0.5503 |
| Tb927.11.14810 | 314.9119 | 225.8001 | 144.7783 | 373.9268 | 459.7801 | 469.1224 | -0.9183 | 0.5503 |
| Tb927.7.4580 | 26.2427 | 40.5629 | 51.3729 | 84.9834 | 85.1143 | 62.2818 | -1.0035 | 0.5503 |
| Tb927.8.2780 | 89.9748 | 320.4468 | 322.2484 | 144.0854 | 101.8114 | 65.2954 | 1.2327 | 0.5494 |
| Tb927.11.1370 | 101.2217 | 16.2252 | 88.7351 | 18.5418 | 39.9101 | 12.5568 | 1.5280 | 0.5494 |
| Tb927.8.5270 | 11.2469 | 73.0132 | 135.4377 | 256.8816 | 180.4097 | 174.7908 | -1.5008 | 0.5470 |
| Tb927.9.4960 | 86.2259 | 108.1677 | 9.3405 | 21.2458 | 35.4304 | 10.7989 | 1.6199 | 0.5470 |
| Tb927.8.3340 | 69.3556 | 74.3653 | 102.7459 | 97.7309 | 222.3560 | 170.0192 | -1.0051 | 0.5443 |
| Tb927.10.5770 | 266.1756 | 56.7880 | 112.0864 | 360.0205 | 365.2992 | 291.0668 | -1.2220 | 0.5438 |
| Tb927.10.470 | 552.9704 | 604.3870 | 490.3780 | 889.6214 | 900.4197 | 898.8164 | -0.7045 | 0.5428 |
| Tb927.4.4280 | 5.6234 | 118.9845 | 4.6703 | 1.9314 | 16.2898 | 9.0409 | 2.2698 | 0.5428 |
| Tb927.11.8320 | 142.4602 | 174.4204 | 191.4810 | 39.0151 | 109.1418 | 96.1852 | 1.0538 | 0.5420 |
| Tb927.7.3920 | 69.3556 | 147.3785 | 326.9187 | 419.5088 | 418.2411 | 391.2702 | -1.1911 | 0.5415 |
| Tb927.6.3140 | 181.8242 | 22.9856 | 154.1188 | 27.8127 | 54.9781 | 47.7159 | 1.4517 | 0.5391 |
| Tb927.10.5040 | 54.3598 | 16.2252 | 46.7027 | 75.3262 | 89.5940 | 90.1579 | -1.1457 | 0.5369 |
| Tb927.8.1860 | 416.1336 | 1153.3380 | 2535.9551 | 569.7749 | 575.0306 | 562.5451 | 1.2640 | 0.5361 |
| Tb927.4.4310 | 418.0081 | 972.1571 | 737.9022 | 271.5605 | 437.7888 | 383.7361 | 0.9613 | 0.5361 |
| Tb927.3.1120 | 217.4392 | 233.9126 | 219.5026 | 368.9051 | 351.8601 | 378.9645 | -0.7121 | 0.5353 |
| Tb927.10.720 | 28.1171 | 6.7605 | 84.0648 | 64.1238 | 136.0200 | 142.3942 | -1.5820 | 0.5353 |
| Tb927.4.5300 | 1.8745 | 1.3521 | 102.7459 | 6.1806 | 8.9594 | 3.7670 | 2.4448 | 0.5346 |
| Tb927.11.12910 | 13.1213 | 254.1941 | 308.2376 | 60.2609 | 70.8607 | 48.2181 | 1.6782 | 0.5308 |
| Tb927.8.3300 | 1.8745 | 56.7880 | 196.1512 | 346.1141 | 320.5022 | 296.0896 | -1.9362 | 0.5264 |
| Tb927.3.5070 | 54.3598 | 208.2228 | 37.3621 | 5.0217 | 39.0956 | 47.9670 | 1.7143 | 0.5264 |
| Tb927.5.4090 | 1996.3168 | 2107.9178 | 4744.9914 | 1712.8012 | 1379.3403 | 1425.7002 | 0.9689 | 0.5260 |
| Tb927.1.3860 | 1134.0579 | 356.9534 | 948.0642 | 522.6477 | 280.1849 | 337.7782 | 1.0954 | 0.5245 |
| Tb927.2.4410 | 181.8242 | 209.5749 | 60.7135 | 343.7964 | 327.0181 | 284.0350 | -1.0625 | 0.5239 |
| Tb927.7.4515 | 80.6025 | 212.2791 | 18.6811 | 298.2144 | 305.4341 | 246.6157 | -1.4288 | 0.5212 |
| Tb927.10.15520 | 125.5899 | 102.7593 | 112.0864 | 152.5838 | 275.7052 | 192.6215 | -0.8672 | 0.5209 |
| Tb927.10.6820 | 91.8493 | 33.8024 | 144.7783 | 198.1658 | 164.9344 | 225.0180 | -1.1464 | 0.5205 |
| Tb927.1.1990 | 1.8745 | 71.6611 | 4.6703 | 7.7258 | 7.3304 | 3.0136 | 2.1555 | 0.5189 |
| Tb927.9.13430 | 253.0542 | 553.0073 | 102.7459 | 101.2075 | 134.7982 | 154.1976 | 1.2270 | 0.5183 |
| Tb927.8.4380 | 114.3430 | 87.8862 | 23.3513 | 203.1875 | 164.1199 | 148.4215 | -1.1658 | 0.5183 |

| | | | | | | | | |
|---|---|---|---|---|---|---|---|---|
| Tb927.8.7970 | 208.0668 | 175.7725 | 252.1944 | 129.0202 | 133.1693 | 108.9931 | 0.7702 | 0.5179 |
| Tb927.10.310 | 1.8745 | 82.4779 | 32.6919 | 77.6439 | 140.4997 | 189.8590 | -1.7896 | 0.5171 |
| Tb927.6.4780 | 373.0207 | 220.3917 | 154.1188 | 369.6777 | 611.6827 | 484.6929 | -0.9655 | 0.5143 |
| Tb927.8.1780 | 95.5983 | 1.3521 | 154.1188 | 231.0003 | 366.9281 | 343.0520 | -1.9200 | 0.5142 |
| Tb927.10.11040 | 198.6944 | 36.5066 | 4.6703 | 244.9066 | 342.9007 | 236.5703 | -1.7677 | 0.5142 |
| Tb927.9.1120 | 157.4560 | 75.7174 | 70.0540 | 173.8296 | 205.2517 | 213.9680 | -0.9573 | 0.5142 |
| Tb927.7.1300 | 103.0962 | 133.8575 | 298.8971 | 89.2325 | 88.7795 | 83.3772 | 1.0198 | 0.5142 |
| Tb927.8.2310 | 63.7322 | 147.3785 | 210.1620 | 33.9933 | 73.7114 | 79.1079 | 1.1621 | 0.5142 |
| Tb927.10.11120 | 5.6234 | 18.9293 | 4.6703 | 3.0903 | 60.2723 | 55.5011 | -1.9605 | 0.5142 |
| Tb927.11.800 | 28.1171 | 1.3521 | 9.3405 | 64.1238 | 30.5434 | 34.6568 | -1.7304 | 0.5142 |
| Tb927.10.4750 | 191.1965 | 75.7174 | 9.3405 | 323.3231 | 245.5690 | 241.8442 | -1.5375 | 0.5134 |
| Tb927.2.5190 | 93.7238 | 135.2096 | 4.6703 | 206.6641 | 248.8270 | 248.3737 | -1.5692 | 0.5134 |
| Tb927.1.740 | 236.1840 | 224.4480 | 18.6811 | 392.8549 | 504.9843 | 419.6486 | -1.4472 | 0.5134 |
| Tb927.5.1650 | 50.6108 | 151.4348 | 88.7351 | 326.7997 | 153.9388 | 158.7181 | -1.1306 | 0.5118 |
| Tb927.3.3790 | 35.6150 | 77.0695 | 28.0216 | 127.8613 | 87.9650 | 87.3954 | -1.0723 | 0.5109 |
| Tb927.4.2440 | 59.9832 | 1.3521 | 56.0432 | 146.4032 | 185.2967 | 71.3227 | -1.7991 | 0.5109 |
| Tb927.3.3050 | 48.7364 | 67.6048 | 4.6703 | 117.8179 | 129.9113 | 82.6238 | -1.4025 | 0.5075 |
| Tb927.11.14070 | 254.9287 | 228.5042 | 831.3075 | 196.2343 | 203.6227 | 199.9044 | 1.1251 | 0.5026 |
| Tb927.11.280 | 116.2175 | 77.0695 | 4.6703 | 226.7511 | 186.1112 | 161.9828 | -1.5140 | 0.5022 |
| Tb927.9.3760 | 269.9245 | 416.4456 | 509.0591 | 167.6490 | 246.7907 | 246.8669 | 0.8503 | 0.5006 |
| Tb927.2.5750 | 183.6986 | 20.2814 | 23.3513 | 183.4868 | 250.0487 | 226.7760 | -1.5265 | 0.4998 |
| Tb927.10.15720 | 7.4979 | 48.6755 | 79.3945 | 151.8112 | 101.4041 | 95.6829 | -1.3958 | 0.4998 |
| Tb927.10.3700 | 7.4979 | 155.4911 | 37.3621 | 139.0637 | 227.2430 | 258.6703 | -1.6263 | 0.4984 |
| Tb927.11.1350 | 5.6234 | 62.1964 | 42.0324 | 1.9314 | 18.7333 | 11.0500 | 1.7926 | 0.4962 |
| Tb927.9.8650 | 119.9665 | 237.9689 | 387.6322 | 145.6306 | 107.1056 | 115.7738 | 1.0079 | 0.4943 |
| Tb927.1.1380 | 104.9706 | 509.7402 | 924.7129 | 191.2126 | 169.4141 | 253.8987 | 1.3212 | 0.4920 |
| Tb927.11.3970 | 97.4727 | 132.5054 | 60.7135 | 136.7460 | 174.7083 | 260.4282 | -0.9586 | 0.4908 |
| Tb927.10.1150 | 178.0752 | 235.2647 | 742.5725 | 207.8230 | 157.1967 | 151.6863 | 1.1540 | 0.4907 |
| Tb927.2.4210 | 91.8493 | 366.4180 | 88.7351 | 404.8299 | 378.3310 | 476.1542 | -1.1927 | 0.4901 |
| Tb927.11.6420 | 843.5141 | 715.2588 | 2316.4525 | 604.5408 | 644.2623 | 637.6348 | 1.0361 | 0.4877 |
| Tb927.9.7200 | 307.4140 | 171.7162 | 266.2052 | 448.0941 | 411.3179 | 418.3929 | -0.7810 | 0.4864 |
| Tb927.9.8400 | 99.3472 | 114.9282 | 4.6703 | 22.0184 | 35.0231 | 17.0773 | 1.5850 | 0.4863 |
| Tb927.9.1920 | 7.4979 | 1.3521 | 14.0108 | 74.9399 | 27.6927 | 0.7534 | -2.2693 | 0.4858 |
| Tb927.10.4590 | 318.6609 | 50.0276 | 149.4485 | 53.3078 | 77.3766 | 86.8931 | 1.2514 | 0.4856 |
| Tb927.4.1080 | 121.8409 | 55.4359 | 107.4161 | 176.9199 | 161.6764 | 182.8271 | -0.8837 | 0.4830 |
| Tb927.7.6450 | 341.1546 | 678.7523 | 98.0756 | 770.2584 | 909.7863 | 923.6789 | -1.2135 | 0.4817 |
| Tb927.10.800 | 328.0333 | 282.5881 | 252.1944 | 523.8066 | 386.0687 | 515.3315 | -0.7212 | 0.4807 |
| Tb927.11.3940 | 193.0710 | 121.6887 | 154.1188 | 292.8063 | 226.0212 | 281.2725 | -0.7723 | 0.4807 |
| Tb927.7.1880 | 110.5941 | 16.2252 | 70.0540 | 143.3129 | 150.6808 | 167.5078 | -1.2371 | 0.4807 |
| Tb927.7.5945 | 29.9916 | 71.6611 | 60.7135 | 92.3228 | 104.2548 | 114.2670 | -0.9406 | 0.4807 |
| Tb927.4.3860 | 41.2385 | 2.7042 | 23.3513 | 1.9314 | 12.2174 | 4.7716 | 1.8232 | 0.4784 |
| Tb927.11.16310 | 112.4686 | 55.4359 | 9.3405 | 141.3814 | 133.9837 | 179.3112 | -1.3317 | 0.4782 |
| Tb927.8.7110 | 288.6693 | 401.5725 | 247.5242 | 476.6795 | 637.3391 | 487.9576 | -0.7672 | 0.4776 |
| Tb927.6.1450 | 393.6399 | 132.5054 | 1013.4480 | 169.5805 | 273.6689 | 188.3521 | 1.2805 | 0.4769 |
| Tb927.10.11440 | 114.3430 | 91.9425 | 116.7567 | 75.3262 | 43.1680 | 62.2818 | 0.8317 | 0.4769 |
| Tb927.3.1150 | 444.2508 | 520.5570 | 2325.7930 | 415.2597 | 452.4497 | 523.6190 | 1.2391 | 0.4755 |
| Tb927.11.14705 | 284.9203 | 263.6587 | 326.9187 | 506.4236 | 444.7120 | 439.2372 | -0.6711 | 0.4716 |
| Tb927.11.10460 | 37.4895 | 93.2946 | 144.7783 | 181.5554 | 192.2198 | 178.8090 | -1.0250 | 0.4716 |
| Tb927.4.5200 | 56.2343 | 13.5210 | 4.6703 | 80.3479 | 39.5028 | 92.4181 | -1.4704 | 0.4710 |
| Tb927.3.3040 | 455.4976 | 1888.8783 | 2956.2791 | 772.9624 | 804.7170 | 766.7188 | 1.1759 | 0.4706 |
| Tb927.11.2720 | 54.3598 | 94.6467 | 37.3621 | 141.3814 | 118.9157 | 104.2215 | -0.9375 | 0.4696 |
| Tb927.11.5180 | 58.1088 | 9.4647 | 84.0648 | 116.2727 | 109.5490 | 137.6226 | -1.2961 | 0.4693 |
| Tb927.8.1540 | 652.3176 | 443.4875 | 2395.8470 | 518.0123 | 496.4322 | 508.5508 | 1.1944 | 0.4692 |
| Tb927.6.3630 | 256.8032 | 132.5054 | 37.3621 | 450.7982 | 279.3704 | 270.2225 | -1.2171 | 0.4689 |
| Tb927.6.520 | 31.8661 | 59.4922 | 168.1296 | 27.4265 | 31.3579 | 49.7250 | 1.2283 | 0.4687 |
| Tb927.9.15380 | 226.8116 | 488.1067 | 439.0051 | 209.7544 | 202.4010 | 235.8169 | 0.8312 | 0.4679 |
| Tb927.9.7720 | 485.4892 | 450.2480 | 378.2916 | 771.4172 | 661.3666 | 657.4746 | -0.6671 | 0.4675 |
| Tb927.9.11030 | 52.4853 | 175.7725 | 37.3621 | 228.6825 | 217.4691 | 159.7226 | -1.1676 | 0.4645 |
| Tb927.7.3300 | 174.3263 | 290.7007 | 256.8647 | 352.6810 | 436.1599 | 424.6713 | -0.7500 | 0.4633 |
| Tb927.7.580 | 702.9284 | 684.1606 | 1905.4690 | 541.9621 | 609.6464 | 540.9474 | 0.9571 | 0.4585 |
| Tb927.9.15080 | 389.8910 | 339.3761 | 1882.1177 | 361.9519 | 371.8151 | 376.4532 | 1.2305 | 0.4583 |
| Tb927.11.400 | 181.8242 | 182.5330 | 1424.4315 | 227.9099 | 221.9488 | 225.7714 | 1.4000 | 0.4583 |
| Tb927.11.13130 | 125.5899 | 105.4635 | 98.0756 | 185.4183 | 174.7083 | 177.0510 | -0.7010 | 0.4583 |
| Tb927.10.7050 | 82.4769 | 45.9713 | 93.4053 | 135.5871 | 108.3273 | 152.9419 | -0.8599 | 0.4583 |
| Tb927.8.6540 | 91.8493 | 79.7737 | 60.7135 | 100.4349 | 163.3054 | 149.9283 | -0.8190 | 0.4583 |
| Tb927.9.10070 | 3.7490 | 110.8719 | 23.3513 | 95.7994 | 191.4054 | 145.1567 | -1.6267 | 0.4581 |
| Tb927.5.3240 | 61.8577 | 95.9988 | 51.3729 | 97.7309 | 133.5765 | 155.2022 | -0.8653 | 0.4568 |
| Tb927.11.15870 | 3.7490 | 813.9619 | 677.1887 | 127.4751 | 151.4953 | 120.5454 | 1.9033 | 0.4564 |
| Tb927.10.5990 | 41.2385 | 44.6192 | 79.3945 | 81.1205 | 102.2186 | 109.4954 | -0.8631 | 0.4553 |
| Tb927.4.4530 | 14.9958 | 75.7174 | 28.0216 | 110.8647 | 97.7389 | 67.3045 | -1.1890 | 0.4553 |
| Tb927.11.7830 | 157.4560 | 155.4911 | 186.8107 | 209.3681 | 325.3891 | 291.3180 | -0.7301 | 0.4538 |
| Tb927.8.3040 | 52.4853 | 1.3521 | 490.3780 | 52.5352 | 37.8738 | 38.6750 | 2.0672 | 0.4537 |
| Tb927.3.730 | 586.7109 | 1350.7440 | 3101.0574 | 770.2584 | 704.5346 | 881.7392 | 1.0948 | 0.4497 |
| Tb927.6.4170 | 76.8535 | 136.5617 | 280.2160 | 340.3198 | 298.9182 | 321.4543 | -0.9767 | 0.4490 |
| Tb927.11.1310 | 71.2301 | 95.9988 | 9.3405 | 120.5219 | 133.1693 | 173.2840 | -1.2404 | 0.4482 |
| Tb927.11.2200 | 61.8577 | 101.4072 | 14.0108 | 140.6088 | 110.3635 | 153.9465 | -1.1561 | 0.4464 |
| Tb927.3.1620 | 7.4979 | 24.3377 | 9.3405 | 9.2709 | 0.4072 | 0.7534 | 2.0158 | 0.4433 |

| | | | | | | | | |
|---|---|---|---|---|---|---|---|---|
| Tb927.9.2550 | 1.8745 | 54.0838 | 140.1080 | 175.7611 | 216.6546 | 214.7214 | -1.6530 | 0.4417 |
| Tb927.3.4710 | 91.8493 | 129.8012 | 14.0108 | 251.4735 | 162.0837 | 149.9283 | -1.2322 | 0.4417 |
| Tb927.11.11650 | 84.3514 | 2.7042 | 4.6703 | 43.6505 | 150.2736 | 137.8738 | -1.8346 | 0.4417 |
| Tb927.10.5820 | 61.8577 | 59.4922 | 23.3513 | 135.9734 | 74.9332 | 81.6193 | -0.9796 | 0.4417 |
| Tb927.9.4895 | 97.4727 | 154.1390 | 93.4053 | 62.1924 | 79.4129 | 59.2681 | 0.7922 | 0.4404 |
| Tb927.11.4990 | 41.2385 | 1.3521 | 4.6703 | 27.4265 | 85.1143 | 50.2272 | -1.7536 | 0.4395 |
| Tb927.11.15470 | 189.3221 | 117.6324 | 275.5458 | 338.3883 | 331.4978 | 341.2941 | -0.8086 | 0.4394 |
| Tb927.10.4960 | 258.6777 | 22.9856 | 56.0432 | 52.1489 | 49.6839 | 24.3602 | 1.4260 | 0.4390 |
| Tb927.8.1710 | 7.4979 | 106.8156 | 46.7027 | 103.5252 | 175.9300 | 138.8783 | -1.3670 | 0.4369 |
| Tb927.11.7550 | 43.1129 | 24.3377 | 4.6703 | 65.6690 | 65.1593 | 42.4420 | -1.2013 | 0.4369 |
| Tb927.4.1190 | 164.9539 | 136.5617 | 312.9079 | 120.1356 | 131.5403 | 79.8613 | 0.8783 | 0.4348 |
| Tb927.8.4490 | 3.7490 | 56.7880 | 695.8698 | 35.9248 | 85.9288 | 70.3181 | 1.9702 | 0.4333 |
| Tb927.7.4780 | 46.8619 | 17.5772 | 84.0648 | 13.9064 | 35.0231 | 12.0545 | 1.2520 | 0.4332 |
| Tb927.11.8040 | 14.9958 | 77.0695 | 98.0756 | 16.9967 | 34.6159 | 28.8807 | 1.2230 | 0.4299 |
| Tb927.11.8220 | 185.5731 | 282.5881 | 224.1728 | 174.2159 | 136.0200 | 71.0715 | 0.8627 | 0.4292 |
| Tb927.10.8040 | 170.5773 | 872.1020 | 892.0210 | 276.9685 | 355.1180 | 274.4919 | 1.0923 | 0.4291 |
| Tb927.4.2210 | 3.7490 | 169.0120 | 9.3405 | 1.1589 | 28.0999 | 13.3102 | 2.1116 | 0.4291 |
| Tb927.9.12500 | 28.1171 | 132.5054 | 60.7135 | 164.5587 | 146.6084 | 152.1885 | -1.0533 | 0.4265 |
| Tb927.3.4730 | 76.8535 | 24.3377 | 32.6919 | 108.1607 | 88.3723 | 73.8340 | -1.0029 | 0.4264 |
| Tb927.4.2750 | 142.4602 | 73.0132 | 4.6703 | 255.3364 | 162.0837 | 181.0692 | -1.4233 | 0.4264 |
| Tb927.11.15750 | 3165.9897 | 2961.0905 | 2068.9283 | 4528.0685 | 4013.4038 | 4365.5004 | -0.6544 | 0.4264 |
| Tb927.11.10470 | 54.3598 | 260.9546 | 65.3837 | 195.8480 | 329.8688 | 330.2441 | -1.1562 | 0.4257 |
| Tb927.3.5450 | 642.9452 | 1156.0422 | 1312.3451 | 675.2315 | 661.3666 | 477.4099 | 0.7772 | 0.4252 |
| Tb927.5.3120 | 275.5479 | 51.3797 | 677.1887 | 158.3781 | 129.0968 | 115.2715 | 1.3113 | 0.4252 |
| Tb927.11.10580 | 18.7448 | 17.5772 | 51.3729 | 1.5452 | 13.0319 | 15.8216 | 1.4832 | 0.4252 |
| Tb927.3.4030 | 701.0540 | 604.3870 | 1443.1125 | 1730.9567 | 1491.3328 | 1633.1387 | -0.8243 | 0.4252 |
| Tb927.10.14160 | 155.5815 | 91.9425 | 4.6703 | 203.9601 | 217.4691 | 264.6975 | -1.4265 | 0.4252 |
| Tb927.5.4280 | 78.7280 | 124.3928 | 4.6703 | 237.1809 | 164.1199 | 152.9419 | -1.3904 | 0.4252 |
| Tb927.10.14740 | 39.3640 | 29.7461 | 9.3405 | 4.2492 | 13.4391 | 15.3193 | 1.2889 | 0.4239 |
| Tb927.2.5010 | 313.0375 | 191.9976 | 42.0324 | 409.4653 | 375.8875 | 417.6395 | -1.1262 | 0.4231 |
| Tb927.11.16500 | 1.8745 | 105.4635 | 14.0108 | 176.5336 | 115.6577 | 106.9840 | -1.6924 | 0.4226 |
| Tb927.3.1550 | 1162.1750 | 1556.2626 | 742.5725 | 1688.8513 | 2119.7125 | 2024.6600 | -0.7510 | 0.4226 |
| Tb927.7.1840 | 103.0962 | 18.9293 | 98.0756 | 135.5871 | 159.6402 | 173.0328 | -1.1061 | 0.4226 |
| Tb927.8.2720 | 73.1046 | 18.9293 | 4.6703 | 75.3262 | 88.7795 | 85.8886 | -1.3324 | 0.4225 |
| Tb927.9.2250 | 7.4979 | 4.0563 | 18.6811 | 4.2492 | 2.4435 | 3.2648 | 1.4652 | 0.4223 |
| Tb927.2.4680 | 350.5270 | 239.3210 | 74.7243 | 460.4554 | 448.7845 | 424.9224 | -0.9958 | 0.4220 |
| Tb927.9.4450 | 275.5479 | 515.1486 | 224.1728 | 758.2834 | 619.4203 | 453.8031 | -0.8460 | 0.4210 |
| Tb927.9.8450 | 170.5773 | 13.5210 | 93.4053 | 310.9619 | 184.4822 | 189.3567 | -1.3066 | 0.4206 |
| Tb927.3.3770 | 52.4853 | 75.7174 | 37.3621 | 109.7058 | 86.3360 | 100.9567 | -0.8132 | 0.4206 |
| Tb927.3.1180 | 326.1588 | 381.2911 | 88.7351 | 159.1507 | 120.9519 | 119.7920 | 1.0024 | 0.4198 |
| Tb927.3.870 | 82.4769 | 68.9569 | 126.0972 | 173.8296 | 118.1012 | 182.3249 | -0.7946 | 0.4194 |
| Tb927.10.14730 | 59.9832 | 68.9569 | 9.3405 | 100.8212 | 110.7708 | 95.9340 | -1.1087 | 0.4194 |
| Tb927.9.12340 | 37.4895 | 12.1689 | 79.3945 | 101.2075 | 101.8114 | 71.0715 | -1.1407 | 0.4180 |
| Tb927.10.13750 | 37.4895 | 1.3521 | 37.3621 | 45.1957 | 75.7477 | 89.4045 | -1.5003 | 0.4178 |
| Tb927.11.9170 | 384.2675 | 121.6887 | 37.3621 | 409.4653 | 442.2685 | 429.6940 | -1.2296 | 0.4159 |
| Tb927.4.410 | 93.7238 | 166.3078 | 14.0108 | 241.8163 | 240.2748 | 169.5169 | -1.2276 | 0.4158 |
| Tb927.11.2810 | 84.3514 | 86.5342 | 4.6703 | 127.8613 | 127.0606 | 190.1101 | -1.3128 | 0.4153 |
| Tb927.7.1610 | 133.0878 | 443.4875 | 1928.8203 | 321.3917 | 291.5877 | 368.9191 | 1.3484 | 0.4138 |
| Tb927.11.9590 | 221.1881 | 17.5772 | 247.5242 | 35.9248 | 90.4085 | 60.2727 | 1.3748 | 0.4128 |
| Tb927.9.6710 | 253.0542 | 67.6048 | 186.8107 | 324.8682 | 326.2036 | 314.4225 | -0.9325 | 0.4117 |
| Tb927.10.9380 | 69.3556 | 128.4491 | 102.7459 | 158.7644 | 186.9257 | 158.4669 | -0.7444 | 0.4099 |
| Tb927.11.4360 | 80.6025 | 4.0563 | 9.3405 | 69.5318 | 87.9650 | 118.0340 | -1.5315 | 0.4099 |
| Tb927.9.13130 | 35.6150 | 64.9006 | 9.3405 | 78.4165 | 109.5490 | 60.2727 | -1.1237 | 0.4097 |
| Tb927.11.16760 | 1201.5390 | 429.9666 | 607.1347 | 396.7178 | 402.3585 | 449.0315 | 0.8435 | 0.4093 |
| Tb927.10.6400 | 35.6150 | 2.7042 | 93.4053 | 169.9667 | 83.4853 | 108.2397 | -1.4981 | 0.4084 |
| Tb927.3.5630 | 239.9329 | 254.1941 | 1349.7072 | 266.5388 | 342.0862 | 198.3976 | 1.1875 | 0.4061 |
| Tb927.8.1810 | 125.5899 | 63.5485 | 154.1188 | 224.8196 | 192.6271 | 177.3022 | -0.8099 | 0.4057 |
| Tb927.1.2120 | 142.4602 | 85.1821 | 4.6703 | 188.1223 | 203.2155 | 212.9635 | -1.3597 | 0.4055 |
| Tb927.8.8215 | 181.8242 | 97.3509 | 23.3513 | 271.9468 | 188.1474 | 202.4158 | -1.1133 | 0.4036 |
| Tb927.2.5230 | 88.1004 | 54.0838 | 18.6811 | 112.7961 | 101.8114 | 108.4908 | -0.9719 | 0.4026 |
| Tb927.10.10445 | 176.2007 | 41.9150 | 158.7891 | 54.8529 | 76.5621 | 54.9988 | 1.0068 | 0.4020 |
| Tb927.10.11890 | 58.1088 | 90.5904 | 135.4377 | 59.8746 | 52.9419 | 46.9625 | 0.8108 | 0.4020 |
| Tb927.5.2640 | 46.8619 | 108.1677 | 9.3405 | 100.8212 | 138.4634 | 147.9192 | -1.2006 | 0.4015 |
| Tb927.11.485 | 101.2217 | 56.7880 | 4.6703 | 150.6523 | 151.9025 | 103.4681 | -1.2909 | 0.4015 |
| Tb927.10.8300 | 56.2343 | 82.4779 | 28.0216 | 115.1138 | 103.8476 | 92.6693 | -0.8648 | 0.4014 |
| Tb927.7.5350 | 352.4015 | 281.2360 | 350.2700 | 533.0775 | 467.1105 | 493.2315 | -0.6044 | 0.4008 |
| Tb927.8.2430 | 194.9455 | 44.6192 | 18.6811 | 185.4183 | 193.4416 | 238.5794 | -1.2429 | 0.3979 |
| Tb927.6.670 | 61.8577 | 44.6192 | 4.6703 | 112.0235 | 57.0144 | 96.1852 | -1.2110 | 0.3973 |
| Tb927.11.3470 | 63.7322 | 286.6444 | 252.1944 | 339.9335 | 438.1961 | 407.5940 | -0.9792 | 0.3949 |
| Tb927.11.14520 | 174.3263 | 177.1246 | 37.3621 | 258.4267 | 235.3879 | 286.2953 | -0.9873 | 0.3939 |
| Tb927.6.3410 | 403.0123 | 233.9126 | 621.1455 | 242.2026 | 225.6140 | 255.4055 | 0.7923 | 0.3938 |
| Tb927.1.1310 | 43.1129 | 98.7030 | 28.0216 | 158.7644 | 111.5853 | 75.5920 | -0.9952 | 0.3920 |
| Tb927.10.11050 | 189.3221 | 82.4779 | 56.0432 | 253.0187 | 195.8851 | 175.0419 | -0.9151 | 0.3918 |
| Tb927.1.3850 | 687.9326 | 553.0073 | 396.9727 | 891.5528 | 812.0474 | 878.2233 | -0.6531 | 0.3918 |
| Tb927.4.2580 | 50.6108 | 25.6898 | 14.0108 | 76.4850 | 68.8245 | 40.4329 | -0.9997 | 0.3913 |
| Tb927.5.3520 | 164.9539 | 699.0337 | 200.8215 | 201.6424 | 203.2155 | 111.0022 | 1.0504 | 0.3903 |
| Tb927.10.14615 | 65.6067 | 66.2527 | 4.6703 | 100.4349 | 124.2099 | 96.1852 | -1.1926 | 0.3903 |

| | | | | | | | | |
|---|---|---|---|---|---|---|---|---|
| Tb927.3.4080 | 80.6025 | 81.1258 | 93.4053 | 126.3162 | 110.3635 | 177.5533 | -0.7065 | 0.3896 |
| Tb927.7.1560 | 26.2427 | 10.8168 | 23.3513 | 15.8378 | 2.0362 | 5.0227 | 1.3840 | 0.3896 |
| Tb927.10.15280 | 208.0668 | 417.7977 | 233.5134 | 513.7631 | 472.4047 | 443.7577 | -0.7295 | 0.3893 |
| Tb927.10.15470 | 179.9497 | 67.6048 | 9.3405 | 229.0688 | 216.2473 | 185.0874 | -1.2783 | 0.3889 |
| Tb927.11.3960 | 307.4140 | 101.4072 | 9.3405 | 325.2545 | 421.0918 | 358.8736 | -1.3930 | 0.3885 |
| Tb927.11.8340 | 31.8661 | 73.0132 | 42.0324 | 43.2643 | 2.8507 | 2.7625 | 1.5955 | 0.3875 |
| Tb927.10.16180 | 86.2259 | 147.3785 | 4.6703 | 178.0788 | 220.3198 | 209.6987 | -1.3301 | 0.3869 |
| Tb927.9.12680 | 427.3805 | 28.3940 | 65.3837 | 74.9399 | 74.1187 | 52.9897 | 1.3713 | 0.3866 |
| Tb927.10.15960 | 26.2427 | 28.3940 | 4.6703 | 31.6756 | 59.0506 | 41.9397 | -1.0798 | 0.3861 |
| Tb927.11.11460 | 1.8745 | 44.6192 | 23.3513 | 97.7309 | 37.0593 | 52.2363 | -1.4102 | 0.3859 |
| Tb927.5.2990 | 768.5351 | 544.8947 | 2428.5389 | 550.8468 | 590.0986 | 735.5779 | 0.9932 | 0.3846 |
| Tb927.8.6650 | 181.8242 | 141.9701 | 18.6811 | 388.9921 | 190.1836 | 202.1646 | -1.1746 | 0.3824 |
| Tb927.11.16290 | 459.2466 | 81.1258 | 303.5674 | 96.1857 | 150.2736 | 164.7453 | 1.0351 | 0.3824 |
| Tb927.7.1250 | 1.8745 | 1.3521 | 4.6703 | 0.3863 | 0.8145 | 0.2511 | 2.3119 | 0.3822 |
| Tb927.10.12700 | 86.2259 | 358.3055 | 84.0648 | 357.3164 | 387.6977 | 338.7827 | -1.0251 | 0.3805 |
| Tb927.10.5290 | 3.7490 | 4.0563 | 23.3513 | 5.0217 | 42.7608 | 34.6568 | -1.5525 | 0.3805 |
| Tb927.9.9550 | 138.7112 | 2.7042 | 168.1296 | 270.0153 | 314.8007 | 287.0487 | -1.5038 | 0.3805 |
| Tb927.2.4850 | 462.9955 | 262.3066 | 331.5890 | 172.2845 | 206.4734 | 269.2180 | 0.7056 | 0.3799 |
| Tb927.11.4850 | 313.0375 | 242.0252 | 238.1836 | 145.2443 | 128.6896 | 218.9908 | 0.6875 | 0.3790 |
| Tb927.5.285b | 29.9916 | 8.1126 | 70.0540 | 9.2709 | 22.3985 | 12.0545 | 1.2545 | 0.3784 |
| Tb927.8.4210 | 292.4182 | 78.4216 | 4.6703 | 383.5840 | 293.2167 | 373.9418 | -1.4756 | 0.3779 |
| Tb927.11.13640 | 1.8745 | 147.3785 | 56.0432 | 247.9969 | 177.9663 | 166.2522 | -1.5214 | 0.3779 |
| Tb927.5.4030 | 149.9581 | 59.4922 | 79.3945 | 53.6940 | 61.0868 | 48.9716 | 0.8231 | 0.3779 |
| Tb927.10.1330 | 1.8745 | 58.1401 | 4.6703 | 8.8846 | 1.6290 | 8.5386 | 1.8016 | 0.3779 |
| Tb927.10.13640 | 20.6192 | 9.4647 | 102.7459 | 19.3144 | 21.9913 | 9.2920 | 1.3427 | 0.3778 |
| Tb927.1.3170 | 972.8530 | 1518.4039 | 3320.5599 | 1261.6168 | 1055.1729 | 846.8312 | 0.8760 | 0.3775 |
| Tb927.3.630 | 172.4518 | 124.3928 | 303.5674 | 283.1491 | 403.5802 | 331.7509 | -0.7757 | 0.3775 |
| Tb927.11.8720 | 127.4644 | 267.7150 | 18.6811 | 346.5004 | 308.2848 | 301.3634 | -1.1937 | 0.3775 |
| Tb927.9.5350 | 99.3472 | 1.3521 | 65.3837 | 6.1806 | 15.0681 | 31.1409 | 1.6556 | 0.3767 |
| Tb927.11.790 | 11.2469 | 18.9293 | 28.0216 | 26.6539 | 40.7245 | 38.6750 | -0.9256 | 0.3757 |
| Tb927.10.7760 | 80.6025 | 29.7461 | 144.7783 | 38.2425 | 54.5709 | 32.1454 | 1.0044 | 0.3757 |
| Tb927.8.2610 | 1.8745 | 71.6611 | 18.6811 | 42.4917 | 108.3273 | 111.2533 | -1.4824 | 0.3737 |
| Tb927.11.4530 | 35.6150 | 132.5054 | 9.3405 | 126.7025 | 140.0924 | 155.7044 | -1.2203 | 0.3733 |
| Tb927.11.5060 | 149.9581 | 14.8731 | 9.3405 | 188.8949 | 179.1880 | 98.6965 | -1.4065 | 0.3721 |
| Tb927.6.1850 | 97.4727 | 12.1689 | 60.7135 | 130.9516 | 114.0287 | 115.2715 | -1.0892 | 0.3712 |
| Tb927.6.1240 | 43.1129 | 1.3521 | 4.6703 | 34.7659 | 91.2230 | 26.8716 | -1.6079 | 0.3710 |
| Tb927.10.4940 | 193.0710 | 123.0407 | 434.3348 | 134.0420 | 132.7620 | 141.1385 | 0.8674 | 0.3705 |
| Tb927.11.4630 | 185.5731 | 120.3366 | 70.0540 | 317.1425 | 171.4503 | 188.3521 | -0.8357 | 0.3701 |
| Tb927.3.4300 | 39.3640 | 4.0563 | 4.6703 | 0.3863 | 7.7377 | 6.0273 | 1.7895 | 0.3694 |
| Tb927.8.2740 | 71.2301 | 86.5342 | 23.3513 | 164.9450 | 70.4535 | 123.3079 | -0.9552 | 0.3687 |
| Tb927.11.15980 | 586.7109 | 553.0073 | 929.3832 | 486.3367 | 408.0599 | 429.6940 | 0.6404 | 0.3674 |
| Tb927.9.6290 | 1.8745 | 1.3521 | 4.6703 | 2.3177 | 6.5159 | 14.5659 | -1.7867 | 0.3659 |
| Tb927.6.4760 | 3.7490 | 101.4072 | 116.7567 | 309.0304 | 154.3460 | 116.5272 | -1.3949 | 0.3643 |
| Tb927.11.9860 | 133.0878 | 45.9713 | 4.6703 | 167.2627 | 164.9344 | 121.8011 | -1.2834 | 0.3640 |
| Tb927.10.13790 | 11.2469 | 4.0563 | 9.3405 | 2.3177 | 0.4072 | 5.0227 | 1.6200 | 0.3633 |
| Tb927.3.2150 | 283.0459 | 63.5485 | 93.4053 | 314.4385 | 200.3648 | 359.3759 | -0.9860 | 0.3626 |
| Tb927.7.5690 | 3.7490 | 55.4359 | 9.3405 | 6.1806 | 10.5884 | 9.5432 | 1.4254 | 0.3624 |
| Tb927.8.1600 | 133.0878 | 1.3521 | 79.3945 | 194.6892 | 181.6315 | 225.7714 | -1.4984 | 0.3598 |
| Tb927.11.11500 | 67.4811 | 110.8719 | 149.4485 | 247.6106 | 122.9881 | 191.1146 | -0.7904 | 0.3594 |
| Tb927.11.530 | 28.1171 | 5.4084 | 4.6703 | 34.3796 | 15.4753 | 45.2045 | -1.2687 | 0.3573 |
| Tb927.6.460 | 7.4979 | 1.3521 | 23.3513 | 22.4047 | 30.1362 | 19.0864 | -1.3287 | 0.3553 |
| Tb927.8.8040 | 204.3179 | 251.4899 | 247.5242 | 334.5254 | 340.8644 | 361.1338 | -0.5609 | 0.3551 |
| Tb927.7.6810 | 84.3514 | 64.9006 | 18.6811 | 71.0770 | 149.4591 | 111.2533 | -0.9507 | 0.3539 |
| Tb927.10.2760 | 219.3137 | 17.5772 | 14.0108 | 145.6306 | 195.4778 | 324.7191 | -1.3979 | 0.3536 |
| Tb927.5.1060 | 84.3514 | 9.4647 | 32.6919 | 55.2392 | 102.2186 | 124.5636 | -1.1542 | 0.3536 |
| Tb927.3.4390 | 31.8661 | 83.8300 | 4.6703 | 6.5669 | 13.8463 | 27.6250 | 1.3572 | 0.3536 |
| Tb927.11.11810 | 781.6564 | 305.5737 | 976.0858 | 434.5741 | 356.3398 | 394.5350 | 0.7964 | 0.3528 |
| Tb927.7.3740 | 116.2175 | 50.0276 | 158.7891 | 188.1223 | 185.2967 | 184.5851 | -0.8000 | 0.3528 |
| Tb927.7.2560 | 1.8745 | 2.7042 | 4.6703 | 0.7726 | 0.8145 | 0.7534 | 1.8827 | 0.3523 |
| Tb927.11.4040 | 33.7406 | 98.7030 | 32.6919 | 83.0519 | 101.8114 | 129.0840 | -0.8983 | 0.3514 |
| Tb927.9.6660 | 3.7490 | 116.2803 | 4.6703 | 117.4316 | 125.8388 | 128.3306 | -1.5457 | 0.3512 |
| Tb927.11.14360 | 104.9706 | 13.5210 | 98.0756 | 180.0102 | 100.9969 | 174.2885 | -1.0871 | 0.3509 |
| Tb927.11.2330 | 121.8409 | 43.2671 | 4.6703 | 20.0870 | 35.0231 | 13.8125 | 1.3231 | 0.3504 |
| Tb927.10.240 | 155.5815 | 262.3066 | 4.6703 | 416.4185 | 377.1093 | 295.8384 | -1.3555 | 0.3496 |
| Tb927.4.170 | 7.4979 | 2.7042 | 23.3513 | 26.6539 | 20.7695 | 20.3420 | -1.1947 | 0.3475 |
| Tb927.11.10720 | 1.8745 | 58.1401 | 4.6703 | 42.8780 | 71.6752 | 72.8295 | -1.4825 | 0.3460 |
| Tb927.2.4990 | 46.8619 | 64.9006 | 51.3729 | 37.4699 | 38.6883 | 18.8352 | 0.7894 | 0.3460 |
| Tb927.10.2020 | 194.9455 | 100.0551 | 4.6703 | 236.4083 | 232.5371 | 269.7203 | -1.2877 | 0.3459 |
| Tb927.10.8230 | 172.4518 | 160.8994 | 130.7675 | 248.3832 | 233.7589 | 214.2192 | -0.5780 | 0.3459 |
| Tb927.10.16125 | 86.2259 | 8.1126 | 4.6703 | 100.8212 | 76.1549 | 80.3636 | -1.3517 | 0.3452 |
| Tb927.1.1420 | 133.0878 | 2.7042 | 182.1404 | 304.0087 | 301.7689 | 237.0726 | -1.4170 | 0.3443 |
| Tb927.4.2820 | 63.7322 | 22.9856 | 37.3621 | 78.0302 | 55.7926 | 87.8977 | -0.8383 | 0.3442 |
| Tb927.3.2660 | 37.4895 | 308.2779 | 32.6919 | 331.4351 | 298.9182 | 250.1316 | -1.2049 | 0.3431 |
| Tb927.3.2950 | 18.7448 | 14.8731 | 74.7243 | 28.1990 | 8.5522 | 8.5386 | 1.2054 | 0.3430 |
| Tb927.7.7180 | 187.4476 | 166.3078 | 14.0108 | 317.9151 | 240.2748 | 246.8669 | -1.1156 | 0.3404 |
| Tb927.8.7090 | 67.4811 | 25.6898 | 172.7999 | 217.8665 | 141.3142 | 162.9874 | -1.0026 | 0.3403 |
| Tb927.4.1030 | 179.9497 | 68.9569 | 37.3621 | 172.2845 | 187.7401 | 182.5760 | -0.9065 | 0.3396 |

| | | | | | | | | |
|---|---|---|---|---|---|---|---|---|
| Tb927.5.660 | 123.7154 | 462.4169 | 4.6703 | 543.1210 | 534.7133 | 534.6690 | -1.4413 | 0.3387 |
| Tb927.4.3350 | 65.6067 | 100.0551 | 4.6703 | 164.5587 | 98.5534 | 126.0704 | -1.1610 | 0.3379 |
| Tb927.4.5220 | 170.5773 | 386.6995 | 214.8323 | 427.6209 | 438.6033 | 385.7452 | -0.6923 | 0.3377 |
| Tb927.11.13650 | 5.6234 | 4.0563 | 14.0108 | 13.5201 | 19.5478 | 12.5568 | -1.1164 | 0.3354 |
| Tb927.11.1600 | 78.7280 | 68.9569 | 177.4702 | 199.3246 | 169.0069 | 169.5169 | -0.7527 | 0.3343 |
| Tb927.10.15130 | 44.9874 | 1.3521 | 4.6703 | 34.3796 | 36.6521 | 73.0806 | -1.4694 | 0.3337 |
| Tb927.2.4090 | 63.7322 | 94.6467 | 4.6703 | 122.4533 | 106.2911 | 135.3624 | -1.1256 | 0.3333 |
| Tb927.9.10250 | 69.3556 | 108.1677 | 23.3513 | 122.8396 | 105.8838 | 145.9101 | -0.8666 | 0.3329 |
| Tb927.8.8010 | 95.5983 | 4.0563 | 46.7027 | 128.6339 | 107.9200 | 105.2261 | -1.2279 | 0.3329 |
| Tb927.8.8140 | 89.9748 | 45.9713 | 37.3621 | 73.0084 | 140.4997 | 93.1715 | -0.8059 | 0.3321 |
| Tb927.2.3730 | 149.9581 | 2.7042 | 1447.7828 | 88.0737 | 180.8170 | 208.6942 | 1.7418 | 0.3306 |
| Tb927.10.10700 | 466.7445 | 598.9786 | 952.7345 | 390.5372 | 442.2685 | 460.3326 | 0.6386 | 0.3305 |
| Tb927.10.6870 | 110.5941 | 194.7018 | 4.6703 | 290.4886 | 181.2242 | 280.5191 | -1.2637 | 0.3305 |
| Tb927.10.8160 | 108.7196 | 160.8994 | 107.4161 | 192.7577 | 147.8301 | 261.1816 | -0.6671 | 0.3303 |
| Tb927.1.1150 | 37.4895 | 79.7737 | 158.7891 | 127.8613 | 199.5503 | 166.2522 | -0.8635 | 0.3303 |
| Tb927.5.3350 | 67.4811 | 43.2671 | 51.3729 | 80.7342 | 111.9925 | 69.8159 | -0.6945 | 0.3299 |
| Tb927.11.2410 | 1578.3087 | 2633.8832 | 3353.2518 | 1627.8178 | 1617.1716 | 1636.9057 | 0.6312 | 0.3288 |
| Tb927.4.980 | 9.3724 | 39.2108 | 261.5350 | 40.9465 | 43.9825 | 36.6659 | 1.3297 | 0.3283 |
| Tb927.10.2010 | 211.8158 | 85.1821 | 4.6703 | 233.7043 | 230.5009 | 267.4600 | -1.2654 | 0.3279 |
| Tb927.11.220 | 103.0962 | 223.0959 | 378.2916 | 382.8115 | 490.3235 | 345.3123 | -0.7997 | 0.3258 |
| Tb927.7.2350 | 59.9832 | 18.9293 | 9.3405 | 25.4950 | 5.2942 | 7.0318 | 1.2520 | 0.3258 |
| Tb927.11.3830 | 815.3970 | 524.6133 | 415.6538 | 912.7987 | 838.9256 | 949.5459 | -0.6189 | 0.3258 |
| Tb927.3.5340 | 28.1171 | 169.0120 | 140.1080 | 143.3129 | 199.5503 | 321.2032 | -0.9808 | 0.3232 |
| Tb927.8.5500 | 1.8745 | 54.0838 | 4.6703 | 89.6188 | 42.7608 | 37.4193 | -1.4321 | 0.3218 |
| Tb927.4.4200 | 1077.8236 | 1312.8853 | 3605.4462 | 1201.7421 | 1102.8207 | 1141.1629 | 0.7977 | 0.3213 |
| Tb927.3.1840 | 217.4392 | 66.2527 | 14.0108 | 217.4802 | 178.7807 | 255.9078 | -1.1176 | 0.3187 |
| Tb927.10.4180 | 18.7448 | 12.1689 | 9.3405 | 11.5886 | 65.9738 | 15.0682 | -1.1733 | 0.3181 |
| Tb927.11.2350 | 24.3682 | 81.1258 | 424.9943 | 63.3512 | 109.5490 | 51.9852 | 1.2257 | 0.3179 |
| Tb927.10.6380 | 344.9036 | 70.3090 | 177.4702 | 366.9736 | 325.7964 | 380.2202 | -0.8567 | 0.3168 |
| Tb927.3.5350 | 14.9958 | 164.9557 | 4.6703 | 136.7460 | 180.8170 | 161.9828 | -1.3538 | 0.3145 |
| Tb927.2.2130 | 181.8242 | 455.6564 | 93.4053 | 531.5324 | 367.3354 | 446.5201 | -0.8712 | 0.3143 |
| Tb927.8.1460 | 275.5479 | 317.7426 | 51.3729 | 485.5641 | 364.8919 | 372.1838 | -0.9131 | 0.3143 |
| Tb927.3.4780 | 71.2301 | 13.5210 | 116.7567 | 148.3346 | 109.9563 | 134.1067 | -0.9908 | 0.3131 |
| Tb927.7.7410 | 119.9665 | 164.9557 | 140.1080 | 271.1742 | 249.2342 | 144.1522 | -0.6428 | 0.3126 |
| Tb927.10.2580 | 37.4895 | 121.6887 | 116.7567 | 174.2159 | 186.5184 | 117.7829 | -0.8011 | 0.3126 |
| Tb927.9.9450 | 388.0165 | 294.7570 | 60.7135 | 525.3517 | 397.8788 | 478.6656 | -0.9067 | 0.3122 |
| Tb927.9.9310 | 404.8868 | 646.3019 | 625.8158 | 747.4674 | 804.3097 | 928.7016 | -0.5659 | 0.3121 |
| Tb927.10.10580 | 9.3724 | 1.3521 | 4.6703 | 1.5452 | 0.4072 | 2.7625 | 1.6716 | 0.3119 |
| Tb927.5.640 | 1.8745 | 1.3521 | 4.6703 | 0.7726 | 0.8145 | 0.2511 | 1.9662 | 0.3095 |
| Tb927.11.2310 | 361.7738 | 213.6312 | 3264.5167 | 514.9220 | 596.6146 | 545.2167 | 1.2107 | 0.3093 |
| Tb927.11.4660 | 46.8619 | 219.0396 | 4.6703 | 223.6608 | 195.8851 | 243.0998 | -1.2749 | 0.3084 |
| Tb927.10.12510 | 3.7490 | 13.5210 | 4.6703 | 4.6355 | 25.6565 | 25.6159 | -1.2775 | 0.3069 |
| Tb927.10.4570 | 58.1088 | 2.7042 | 18.6811 | 80.3479 | 43.5753 | 60.5238 | -1.2091 | 0.3069 |
| Tb927.11.10220 | 5.6234 | 1.3521 | 37.3621 | 38.6288 | 24.0275 | 37.1682 | -1.3151 | 0.3061 |
| Tb927.10.9420 | 5.6234 | 102.7593 | 4.6703 | 75.3262 | 76.5621 | 147.1658 | -1.3697 | 0.3060 |
| Tb927.5.2010 | 1621.4216 | 2155.2412 | 705.2103 | 2048.8718 | 2628.7693 | 2678.1163 | -0.7131 | 0.3049 |
| Tb927.10.11230 | 418.0081 | 351.5450 | 60.7135 | 424.9169 | 648.3347 | 509.3042 | -0.9232 | 0.3042 |
| Tb927.11.9510 | 172.4518 | 159.5473 | 18.6811 | 188.5086 | 275.7052 | 233.0544 | -0.9750 | 0.3024 |
| Tb927.10.14300 | 82.4769 | 1.3521 | 154.1188 | 193.9166 | 237.0168 | 173.0328 | -1.3599 | 0.3009 |
| Tb927.5.550 | 97.4727 | 319.0947 | 228.8431 | 247.9969 | 405.6165 | 444.7622 | -0.7667 | 0.3001 |
| Tb927.11.3450 | 129.3388 | 310.9821 | 102.7459 | 304.3950 | 279.3704 | 329.2395 | -0.7380 | 0.2993 |
| Tb927.11.16840 | 61.8577 | 219.0396 | 18.6811 | 200.4835 | 207.6952 | 212.2101 | -1.0307 | 0.2993 |
| Tb927.3.3660 | 198.6944 | 44.6192 | 84.0648 | 166.4901 | 175.1155 | 245.8623 | -0.8409 | 0.2986 |
| Tb927.11.18290 | 3.7490 | 4.0563 | 9.3405 | 0.7726 | 0.4072 | 4.0182 | 1.5979 | 0.2986 |
| Tb927.11.1560 | 1.8745 | 148.7306 | 4.6703 | 191.2126 | 146.2011 | 117.7829 | -1.5309 | 0.2978 |
| Tb927.9.14410 | 230.5605 | 123.0407 | 102.7459 | 244.9066 | 252.4922 | 221.5021 | -0.6469 | 0.2969 |
| Tb927.11.5790 | 108.7196 | 90.5904 | 84.0648 | 134.0420 | 140.9069 | 139.1295 | -0.5407 | 0.2953 |
| Tb927.8.5050 | 3.7490 | 40.5629 | 4.6703 | 65.2827 | 18.7333 | 38.4238 | -1.2539 | 0.2953 |
| Tb927.7.6210 | 176.2007 | 178.4767 | 32.6919 | 276.9685 | 227.6502 | 203.4203 | -0.8533 | 0.2914 |
| Tb927.10.12030 | 76.8535 | 22.9856 | 9.3405 | 71.4633 | 71.2680 | 73.8340 | -0.9530 | 0.2904 |
| Tb927.11.9100 | 369.2717 | 469.1774 | 93.4053 | 521.1026 | 568.9219 | 550.9928 | -0.8087 | 0.2898 |
| Tb927.11.11490 | 106.8451 | 110.8719 | 4.6703 | 114.7276 | 193.4416 | 173.7862 | -1.0938 | 0.2892 |
| Tb927.6.3800 | 33.7406 | 2.7042 | 23.3513 | 39.0151 | 45.2042 | 37.6704 | -1.0564 | 0.2883 |
| Tb927.6.160 | 268.0500 | 304.2216 | 23.3513 | 390.1509 | 448.7845 | 366.4077 | -1.0075 | 0.2876 |
| Tb927.9.6910 | 88.1004 | 110.8719 | 65.3837 | 54.4666 | 55.7926 | 67.0534 | 0.5931 | 0.2839 |
| Tb927.11.460 | 506.1085 | 412.3893 | 172.7999 | 650.1228 | 535.5278 | 561.7917 | -0.6728 | 0.2839 |
| Tb927.6.2800 | 108.7196 | 146.0264 | 9.3405 | 173.8296 | 169.0069 | 194.1283 | -1.0025 | 0.2838 |
| Tb927.10.6450 | 48.7364 | 116.2803 | 4.6703 | 86.5285 | 151.4953 | 128.8329 | -1.0816 | 0.2830 |
| Tb927.11.7360 | 1130.3089 | 1526.5165 | 2068.9283 | 1111.7370 | 1150.0611 | 972.6505 | 0.5457 | 0.2828 |
| Tb927.11.9420 | 46.8619 | 56.7880 | 495.0483 | 67.9867 | 120.5447 | 86.1397 | 1.1114 | 0.2820 |
| Tb927.11.3300 | 159.3304 | 75.7174 | 4.6703 | 161.8547 | 141.3142 | 222.7578 | -1.1164 | 0.2819 |
| Tb927.6.4590 | 89.9748 | 63.5485 | 130.7675 | 109.3195 | 168.1924 | 157.2113 | -0.6342 | 0.2819 |
| Tb927.8.5540 | 1.8745 | 82.4779 | 9.3405 | 92.3228 | 53.7564 | 90.9113 | -1.3048 | 0.2808 |
| Tb927.3.3810 | 234.3095 | 56.7880 | 149.4485 | 126.7025 | 333.1268 | 333.0066 | -0.8503 | 0.2807 |
| Tb927.9.10160 | 3.7490 | 233.9126 | 172.7999 | 54.8529 | 59.8651 | 58.0125 | 1.2476 | 0.2806 |
| Tb927.3.3260 | 232.4350 | 213.6312 | 172.7999 | 381.6526 | 287.1080 | 239.3328 | -0.5480 | 0.2800 |
| Tb927.10.9720 | 191.1965 | 137.9138 | 42.0324 | 268.4702 | 199.5503 | 177.3022 | -0.7815 | 0.2800 |

| | | | | | | | | |
|---|---|---|---|---|---|---|---|---|
| Tb927.11.8780 | 9.3724 | 200.1102 | 9.3405 | 181.1691 | 184.4822 | 174.7908 | -1.2859 | 0.2800 |
| Tb927.9.2060 | 151.8325 | 186.5893 | 46.7027 | 309.0304 | 163.3054 | 198.3976 | -0.7837 | 0.2800 |
| Tb927.3.4740 | 80.6025 | 18.9293 | 116.7567 | 133.6557 | 115.2505 | 134.6090 | -0.8536 | 0.2800 |
| Tb927.9.14070 | 1.8745 | 17.5772 | 4.6703 | 8.1120 | 23.2130 | 27.8761 | -1.2139 | 0.2800 |
| Tb927.10.4730 | 48.7364 | 73.0132 | 28.0216 | 33.2208 | 33.8014 | 27.6250 | 0.6992 | 0.2800 |
| Tb927.3.1880 | 206.1923 | 270.4192 | 130.7675 | 103.1389 | 129.0968 | 165.4988 | 0.6202 | 0.2793 |
| Tb927.6.2160 | 373.0207 | 895.0876 | 3054.3547 | 717.3369 | 729.3766 | 828.7494 | 0.9238 | 0.2782 |
| Tb927.8.7170 | 170.5773 | 4.0563 | 4.6703 | 152.5838 | 169.0069 | 158.4669 | -1.4094 | 0.2779 |
| Tb927.3.4990 | 134.9623 | 20.2814 | 93.4053 | 51.3763 | 49.6839 | 31.3920 | 0.9019 | 0.2778 |
| Tb927.10.11410 | 108.7196 | 277.1797 | 9.3405 | 297.4418 | 350.6383 | 212.9635 | -1.1104 | 0.2769 |
| Tb927.9.7285 | 241.8074 | 102.7593 | 4.6703 | 44.8094 | 30.1362 | 76.8477 | 1.2115 | 0.2753 |
| Tb927.11.10130 | 196.8200 | 139.2659 | 4.6703 | 234.4768 | 214.6183 | 302.6191 | -1.1289 | 0.2753 |
| Tb927.10.6310 | 37.4895 | 18.9293 | 9.3405 | 28.9716 | 37.4666 | 55.2500 | -0.8382 | 0.2750 |
| Tb927.10.8880 | 1.8745 | 1.3521 | 28.0216 | 0.3863 | 1.2217 | 7.0318 | 1.7206 | 0.2744 |
| Tb927.4.2170 | 59.9832 | 22.9856 | 28.0216 | 6.5669 | 12.6246 | 36.6659 | 0.9930 | 0.2738 |
| Tb927.10.7220 | 260.5521 | 366.4180 | 695.8698 | 358.8616 | 242.3110 | 226.7760 | 0.6704 | 0.2738 |
| Tb927.11.12940 | 228.6861 | 78.4216 | 4.6703 | 46.3546 | 61.0868 | 30.6386 | 1.1867 | 0.2724 |
| Tb927.3.1110 | 37.4895 | 6.7605 | 4.6703 | 26.6539 | 30.1362 | 47.2136 | -1.0409 | 0.2722 |
| Tb927.9.13860 | 103.0962 | 27.0419 | 112.0864 | 68.7593 | 38.2811 | 24.3602 | 0.8683 | 0.2698 |
| Tb927.8.4680 | 230.5605 | 94.6467 | 102.7459 | 283.5354 | 201.1792 | 198.6487 | -0.6693 | 0.2697 |
| Tb927.11.14110 | 138.7112 | 82.4779 | 18.6811 | 106.2292 | 138.4634 | 201.1601 | -0.8730 | 0.2694 |
| Tb927.10.12050 | 292.4182 | 159.5473 | 23.3513 | 275.0371 | 281.4066 | 365.6543 | -0.9454 | 0.2681 |
| Tb927.2.1890 | 29.9916 | 118.9845 | 154.1188 | 159.1507 | 147.4228 | 216.7305 | -0.8014 | 0.2681 |
| Tb927.10.910 | 58.1088 | 317.7426 | 112.0864 | 347.2730 | 218.2836 | 310.1532 | -0.8361 | 0.2677 |
| Tb927.3.1990 | 1171.5474 | 1836.1465 | 747.2427 | 2081.3200 | 1830.9755 | 1779.0488 | -0.5980 | 0.2673 |
| Tb927.11.6590 | 69.3556 | 33.8024 | 9.3405 | 64.5101 | 63.5303 | 80.3636 | -0.8479 | 0.2669 |
| Tb927.10.10690 | 59.9832 | 64.9006 | 42.0324 | 47.8997 | 33.3941 | 27.8761 | 0.6336 | 0.2658 |
| Tb927.10.13670 | 103.0962 | 160.8994 | 70.0540 | 235.2494 | 144.9794 | 147.1658 | -0.6421 | 0.2636 |
| Tb927.9.8410 | 1.8745 | 2.7042 | 9.3405 | 20.4733 | 15.4753 | 0.5023 | -1.5428 | 0.2634 |
| Tb927.3.4450 | 80.6025 | 50.0276 | 9.3405 | 4.6355 | 38.2811 | 23.1045 | 1.1079 | 0.2625 |
| Tb927.2.4580 | 65.6067 | 16.2252 | 4.6703 | 133.6557 | 17.5116 | 48.7204 | -1.1786 | 0.2606 |
| Tb927.11.8170 | 185.5731 | 68.9569 | 23.3513 | 144.8580 | 177.9663 | 188.8544 | -0.8641 | 0.2603 |
| Tb927.11.12060 | 164.9539 | 54.0838 | 18.6811 | 172.2845 | 114.4360 | 162.2340 | -0.8994 | 0.2603 |
| Tb927.11.4240 | 511.7319 | 154.1390 | 345.5998 | 242.5889 | 192.2198 | 199.4021 | 0.6720 | 0.2603 |
| Tb927.5.3980 | 144.3346 | 934.2984 | 793.9454 | 291.2612 | 381.9962 | 380.4713 | 0.8288 | 0.2601 |
| Tb927.11.9850 | 80.6025 | 55.4359 | 4.6703 | 110.4784 | 123.3954 | 51.7341 | -0.9885 | 0.2583 |
| Tb927.6.3420 | 63.7322 | 382.6432 | 4.6703 | 344.5689 | 368.1499 | 353.0975 | -1.2312 | 0.2581 |
| Tb927.2.4470 | 504.2340 | 339.3761 | 65.3837 | 472.0440 | 579.1030 | 580.8780 | -0.8379 | 0.2577 |
| Tb927.11.4230 | 232.4350 | 136.5617 | 312.9079 | 399.0356 | 372.6296 | 257.4146 | -0.6029 | 0.2576 |
| Tb927.3.4590 | 301.7906 | 179.8288 | 107.4161 | 90.7777 | 108.7345 | 170.5215 | 0.6782 | 0.2576 |
| Tb927.6.4260 | 20.6192 | 25.6898 | 88.7351 | 59.8746 | 98.5534 | 69.5647 | -0.8143 | 0.2565 |
| Tb927.7.2220 | 194.9455 | 517.8528 | 396.9727 | 200.0972 | 283.0356 | 237.8260 | 0.6224 | 0.2564 |
| Tb927.10.14720 | 1.8745 | 2.7042 | 46.7027 | 11.2024 | 4.0725 | 2.7625 | 1.4121 | 0.2564 |
| Tb927.3.4150 | 564.2172 | 308.2779 | 42.0324 | 657.4623 | 540.0075 | 553.5042 | -0.9315 | 0.2552 |
| Tb927.9.13795 | 99.3472 | 24.3377 | 107.4161 | 60.2609 | 44.3898 | 23.3557 | 0.8372 | 0.2551 |
| Tb927.10.9670 | 1.8745 | 1.3521 | 4.6703 | 0.3863 | 0.4072 | 1.2557 | 1.7382 | 0.2533 |
| Tb927.9.10890 | 206.1923 | 365.0660 | 593.1239 | 647.8051 | 546.5234 | 584.6451 | -0.6176 | 0.2524 |
| Tb927.9.4940 | 110.5941 | 21.6335 | 14.0108 | 78.8028 | 103.0331 | 100.2033 | -0.9254 | 0.2524 |
| Tb927.8.1630 | 3.7490 | 5.4084 | 9.3405 | 2.3177 | 1.2217 | 4.0182 | 1.1887 | 0.2506 |
| Tb927.10.2870 | 48.7364 | 10.8168 | 84.0648 | 111.2510 | 104.2548 | 45.9579 | -0.9018 | 0.2501 |
| Tb927.8.6870 | 406.7613 | 348.8408 | 74.7243 | 443.4587 | 486.6583 | 484.4417 | -0.7606 | 0.2500 |
| Tb927.11.640 | 650.4431 | 171.7162 | 126.0972 | 405.6025 | 648.3347 | 620.3064 | -0.8162 | 0.2497 |
| Tb927.4.4470 | 1814.4926 | 1354.8003 | 3245.8357 | 1352.7807 | 1363.8650 | 1583.4137 | 0.5757 | 0.2497 |
| Tb927.5.4020 | 29.9916 | 106.8156 | 681.8590 | 113.9550 | 188.5546 | 73.8340 | 1.1135 | 0.2497 |
| Tb927.10.350 | 1.8745 | 9.4647 | 42.0324 | 0.7726 | 9.3666 | 9.5432 | 1.3629 | 0.2497 |
| Tb927.9.13820 | 88.1004 | 45.9713 | 74.7243 | 64.1238 | 41.1318 | 21.5977 | 0.7145 | 0.2495 |
| Tb927.10.11980 | 281.1714 | 170.3641 | 4.6703 | 356.5439 | 253.7139 | 380.4713 | -1.1103 | 0.2484 |
| Tb927.7.1760 | 1.8745 | 102.7593 | 112.0864 | 137.5185 | 185.2967 | 151.1840 | -1.1372 | 0.2483 |
| Tb927.10.11990 | 80.6025 | 45.9713 | 18.6811 | 19.7007 | 24.8420 | 41.1863 | 0.7881 | 0.2478 |
| Tb927.5.3620 | 251.1798 | 325.8552 | 892.0210 | 325.6408 | 224.7995 | 345.0611 | 0.7081 | 0.2469 |
| Tb927.5.940 | 1.8745 | 27.0419 | 9.3405 | 32.4482 | 26.0637 | 22.1000 | -1.0237 | 0.2469 |
| Tb927.4.4690 | 136.8367 | 124.3928 | 719.2211 | 239.8849 | 112.8070 | 175.2931 | 0.8845 | 0.2458 |
| Tb927.11.3890 | 871.6313 | 1143.8733 | 1092.8425 | 755.5794 | 743.2229 | 801.6267 | 0.4339 | 0.2449 |
| Tb927.9.8130 | 37.4895 | 37.8587 | 4.6703 | 13.5201 | 10.9956 | 20.3420 | 0.8909 | 0.2439 |
| Tb927.11.5030 | 202.4434 | 183.8851 | 102.7459 | 297.0555 | 219.9125 | 207.1874 | -0.5542 | 0.2434 |
| Tb927.11.5600 | 423.6315 | 73.0132 | 158.7891 | 70.6907 | 97.7389 | 195.1328 | 0.8511 | 0.2431 |
| Tb927.10.4500 | 44.9874 | 1.3521 | 415.6538 | 38.2425 | 19.5478 | 110.2488 | 1.4489 | 0.2431 |
| Tb927.11.10850 | 361.7738 | 58.1401 | 65.3837 | 247.6106 | 394.6208 | 254.6521 | -0.8801 | 0.2425 |
| Tb927.4.4650 | 172.4518 | 175.7725 | 32.6919 | 190.4400 | 239.8676 | 219.4930 | -0.7533 | 0.2422 |
| Tb927.10.10800 | 181.8242 | 171.7162 | 200.8215 | 278.1274 | 254.1212 | 224.0135 | -0.4519 | 0.2422 |
| Tb927.2.2530 | 20.6192 | 150.0827 | 336.2592 | 72.2359 | 104.6621 | 83.8795 | 0.9486 | 0.2400 |
| Tb927.5.1470 | 807.8991 | 673.3439 | 116.7567 | 839.4039 | 1039.6976 | 885.2551 | -0.7868 | 0.2390 |
| Tb927.10.9350 | 294.2927 | 64.9006 | 93.4053 | 301.6910 | 280.1849 | 186.3431 | -0.7584 | 0.2390 |
| Tb927.11.9090 | 37.4895 | 73.0132 | 4.6703 | 47.5134 | 80.6346 | 95.6829 | -0.9130 | 0.2390 |
| Tb927.6.3870 | 129.3388 | 116.2803 | 4.6703 | 64.8964 | 27.6927 | 30.8898 | 1.0368 | 0.2390 |
| Tb927.2.2520 | 39.3640 | 35.1545 | 37.3621 | 66.4415 | 53.3492 | 45.2045 | -0.5613 | 0.2389 |
| Tb927.11.16520 | 247.4308 | 189.2935 | 9.3405 | 288.1709 | 296.0674 | 302.6191 | -0.9809 | 0.2388 |

| | | | | | | | | |
|---|---|---|---|---|---|---|---|---|
| Tb927.11.14230 | 104.9706 | 64.9006 | 172.7999 | 163.0136 | 149.8663 | 197.6442 | -0.5975 | 0.2388 |
| Tb927.11.16020 | 626.0749 | 469.1774 | 2554.6361 | 770.6447 | 569.3291 | 759.1847 | 0.7955 | 0.2387 |
| Tb927.11.5580 | 78.7280 | 22.9856 | 200.8215 | 179.2377 | 200.7720 | 151.4351 | -0.8376 | 0.2382 |
| Tb927.3.5510 | 93.7238 | 191.9976 | 298.8971 | 331.0489 | 290.3660 | 269.4691 | -0.6186 | 0.2381 |
| Tb927.11.2540 | 196.8200 | 225.8001 | 163.4593 | 118.9767 | 147.8301 | 157.2113 | 0.4732 | 0.2381 |
| Tb927.11.13990 | 74.9790 | 45.9713 | 4.6703 | 93.8680 | 103.8476 | 45.9579 | -0.9196 | 0.2381 |
| Tb927.10.11020 | 43.1129 | 54.0838 | 4.6703 | 71.8496 | 57.0144 | 59.5193 | -0.8316 | 0.2377 |
| Tb927.3.2770 | 429.2550 | 150.0827 | 9.3405 | 514.1494 | 360.4122 | 362.1384 | -1.0647 | 0.2375 |
| Tb927.5.1330 | 71.2301 | 231.2084 | 4.6703 | 86.1422 | 13.8463 | 36.4147 | 1.1835 | 0.2365 |
| Tb927.1.2380 | 11.2469 | 21.6335 | 28.0216 | 38.6288 | 36.6521 | 21.5977 | -0.7115 | 0.2353 |
| Tb927.11.13840 | 485.4892 | 589.5139 | 200.8215 | 608.0174 | 607.2030 | 719.2541 | -0.5946 | 0.2346 |
| Tb927.6.1690 | 194.9455 | 147.3785 | 4.6703 | 175.3748 | 271.6327 | 264.1953 | -1.0230 | 0.2346 |
| Tb927.10.2030 | 395.5144 | 508.3881 | 812.6265 | 368.5188 | 460.1873 | 363.6452 | 0.5215 | 0.2332 |
| Tb927.11.3790 | 438.6273 | 244.7294 | 4.6703 | 638.9204 | 392.1774 | 470.3781 | -1.1207 | 0.2327 |
| Tb927.11.12440 | 283.0459 | 68.9569 | 130.7675 | 264.6073 | 215.8401 | 295.5873 | -0.6834 | 0.2323 |
| Tb927.10.7240 | 185.5731 | 350.1929 | 9.3405 | 380.8800 | 349.4166 | 370.6770 | -1.0052 | 0.2315 |
| Tb927.10.9660 | 172.4518 | 570.5846 | 84.0648 | 81.8931 | 145.7939 | 233.3055 | 0.8496 | 0.2315 |
| Tb927.7.2040 | 204.3179 | 58.1401 | 4.6703 | 154.1289 | 169.8213 | 228.7851 | -1.0359 | 0.2315 |
| Tb927.9.13225 | 14.9958 | 17.5772 | 9.3405 | 32.0619 | 17.9188 | 21.8488 | -0.7205 | 0.2315 |
| Tb927.11.350 | 16.8703 | 62.1964 | 121.4269 | 105.8429 | 118.5084 | 111.5045 | -0.7742 | 0.2313 |
| Tb927.6.2060 | 101.2217 | 136.5617 | 4.6703 | 157.6055 | 134.7982 | 183.3294 | -0.9518 | 0.2304 |
| Tb927.5.2060 | 88.1004 | 193.3497 | 116.7567 | 137.9048 | 228.4647 | 232.5521 | -0.5824 | 0.2301 |
| Tb927.11.8980 | 1445.2209 | 928.8900 | 798.6157 | 1534.3361 | 1477.4865 | 1410.6320 | -0.4778 | 0.2300 |
| Tb927.3.4750 | 283.0459 | 367.7701 | 714.5509 | 305.1676 | 302.1761 | 315.6782 | 0.5586 | 0.2291 |
| Tb927.10.14240 | 605.4557 | 283.9402 | 32.6919 | 571.3200 | 590.9131 | 574.3485 | -0.9083 | 0.2278 |
| Tb927.11.6760 | 631.6984 | 219.0396 | 107.4161 | 670.9823 | 469.5540 | 476.1542 | -0.7499 | 0.2273 |
| Tb927.10.12370 | 1.8745 | 208.2228 | 270.8755 | 387.8332 | 334.3485 | 348.3259 | -1.1585 | 0.2273 |
| Tb927.3.5490 | 629.8239 | 191.9976 | 261.5350 | 552.3919 | 580.7320 | 538.1849 | -0.6236 | 0.2271 |
| Tb927.3.4790 | 296.1672 | 351.5450 | 663.1779 | 296.2829 | 280.9994 | 324.7191 | 0.5328 | 0.2267 |
| Tb927.6.3730 | 149.9581 | 220.3917 | 32.6919 | 220.5705 | 197.1068 | 262.6885 | -0.7390 | 0.2258 |
| Tb927.7.6730 | 13.1213 | 1.3521 | 177.4702 | 168.0353 | 142.9431 | 135.3624 | -1.2460 | 0.2247 |
| Tb927.7.5910 | 151.8325 | 33.8024 | 9.3405 | 112.4098 | 135.2055 | 125.3170 | -0.9169 | 0.2245 |
| Tb927.5.1510 | 104.9706 | 118.9845 | 14.0108 | 181.1691 | 123.3954 | 113.2624 | -0.7873 | 0.2225 |
| Tb927.7.2510 | 433.0039 | 869.3978 | 1354.3775 | 600.2916 | 517.6090 | 654.7121 | 0.5812 | 0.2224 |
| Tb927.11.14740 | 373.0207 | 39.2108 | 93.4053 | 239.8849 | 328.2398 | 341.7964 | -0.8442 | 0.2224 |
| Tb927.6.2240 | 294.2927 | 74.3653 | 84.0648 | 276.9685 | 237.8313 | 222.2555 | -0.6967 | 0.2224 |
| Tb927.2.3930 | 1.8745 | 21.6335 | 32.6919 | 33.9933 | 24.0275 | 44.7022 | -0.9273 | 0.2224 |
| Tb927.10.12400 | 3.7490 | 39.2108 | 9.3405 | 0.3863 | 17.9188 | 2.5114 | 1.3626 | 0.2223 |
| Tb927.11.6740 | 37.4895 | 301.5174 | 4.6703 | 166.4901 | 267.9675 | 317.6873 | -1.1179 | 0.2221 |
| Tb927.4.1980 | 211.8158 | 186.5893 | 4.6703 | 343.0238 | 240.6821 | 227.5294 | -0.9984 | 0.2221 |
| Tb927.11.5630 | 88.1004 | 160.8994 | 9.3405 | 156.4467 | 141.7214 | 178.8090 | -0.8628 | 0.2221 |
| Tb927.10.14620 | 26.2427 | 17.5772 | 14.0108 | 5.0217 | 11.8101 | 17.0773 | 0.7887 | 0.2221 |
| Tb927.5.3310 | 164.9539 | 400.2205 | 9.3405 | 273.4919 | 464.2598 | 419.8997 | -1.0025 | 0.2218 |
| Tb927.1.3320 | 148.0836 | 339.3761 | 4.6703 | 295.5104 | 335.9775 | 388.5077 | -1.0424 | 0.2218 |
| Tb927.5.3920 | 116.2175 | 331.2635 | 453.0159 | 596.4287 | 462.2236 | 347.0702 | -0.6478 | 0.2215 |
| Tb927.9.9320 | 101.2217 | 170.3641 | 4.6703 | 170.7393 | 208.1024 | 160.2249 | -0.9464 | 0.2211 |
| Tb927.10.15870 | 3.7490 | 18.9293 | 4.6703 | 26.6539 | 19.5478 | 9.7943 | -0.9403 | 0.2203 |
| Tb927.2.4830 | 406.7613 | 297.4611 | 205.4918 | 520.3300 | 349.8238 | 422.6622 | -0.5015 | 0.2202 |
| Tb927.7.540 | 787.2799 | 1659.0219 | 1433.7720 | 959.1532 | 824.6720 | 974.4084 | 0.4921 | 0.2185 |
| Tb927.2.4670 | 238.0584 | 658.4708 | 214.8323 | 429.5523 | 572.1798 | 725.2813 | -0.6309 | 0.2176 |
| Tb927.11.1960 | 54.3598 | 50.0276 | 42.0324 | 36.6974 | 29.7289 | 37.4193 | 0.5078 | 0.2170 |
| Tb927.6.2940 | 1000.9701 | 1425.1093 | 1559.8692 | 1104.7838 | 1019.3353 | 811.6722 | 0.4404 | 0.2164 |
| Tb927.10.6210 | 69.3556 | 50.0276 | 18.6811 | 72.2359 | 38.2811 | 121.8011 | -0.7218 | 0.2145 |
| Tb927.2.1080 | 376.7696 | 105.4635 | 210.1620 | 288.5572 | 392.1774 | 372.4350 | -0.6053 | 0.2140 |
| Tb927.9.13030 | 50.6108 | 1.3521 | 112.0864 | 107.7744 | 100.9969 | 124.0613 | -1.0478 | 0.2126 |
| Tb927.8.6380 | 7.4979 | 1.3521 | 98.0756 | 56.3981 | 105.8838 | 67.8068 | -1.1594 | 0.2126 |
| Tb927.2.2510 | 54.3598 | 29.7461 | 32.6919 | 66.8278 | 61.9013 | 44.7022 | -0.5601 | 0.2126 |
| Tb927.9.4350 | 129.3388 | 154.1390 | 378.2916 | 352.6810 | 342.0862 | 286.0441 | -0.5810 | 0.2122 |
| Tb927.11.4170 | 747.9159 | 834.2433 | 266.2052 | 1005.1215 | 861.7314 | 881.9903 | -0.5684 | 0.2115 |
| Tb927.10.5050 | 91.8493 | 319.0947 | 168.1296 | 304.0087 | 273.2617 | 297.0941 | -0.5897 | 0.2106 |
| Tb927.11.1890 | 369.2717 | 224.4480 | 4.6703 | 388.2195 | 427.2005 | 397.0463 | -1.0125 | 0.2105 |
| Tb927.2.4560 | 3.7490 | 82.4779 | 4.6703 | 115.1138 | 52.9419 | 32.8988 | -1.1062 | 0.2105 |
| Tb927.3.3480 | 140.5857 | 117.6324 | 4.6703 | 126.7025 | 225.6140 | 146.9147 | -0.9079 | 0.2093 |
| Tb927.6.1730 | 1.8745 | 64.9006 | 4.6703 | 83.0519 | 50.4984 | 26.3693 | -1.1174 | 0.2088 |
| Tb927.10.12730 | 7.4979 | 70.3090 | 28.0216 | 24.7224 | 6.1087 | 25.6159 | 0.9211 | 0.2085 |
| Tb927.10.10380 | 148.0836 | 181.1809 | 60.7135 | 223.2745 | 169.0069 | 188.8544 | -0.5574 | 0.2084 |
| Tb927.8.3060 | 76.8535 | 289.3486 | 98.0756 | 210.1407 | 262.6733 | 254.1498 | -0.6365 | 0.2076 |
| Tb927.5.2790 | 39.3640 | 247.4336 | 4.6703 | 220.5705 | 184.0749 | 189.3567 | -1.0117 | 0.2072 |
| Tb927.9.8040 | 183.6986 | 6.7605 | 280.2160 | 253.7912 | 351.4528 | 304.8793 | -0.9598 | 0.2067 |
| Tb927.5.2300 | 219.3137 | 6.7605 | 663.1779 | 167.6490 | 116.8794 | 139.8829 | 1.0617 | 0.2067 |
| Tb927.10.2000 | 189.3221 | 31.0982 | 915.3724 | 215.5487 | 195.8851 | 174.5397 | 0.9489 | 0.2065 |
| Tb927.9.13920 | 97.4727 | 27.0419 | 107.4161 | 71.0770 | 47.2405 | 18.8352 | 0.7446 | 0.2064 |
| Tb927.10.14370 | 159.3304 | 79.7737 | 191.4810 | 244.1340 | 184.0749 | 183.3294 | -0.5192 | 0.2054 |
| Tb927.9.4200 | 99.3472 | 117.6324 | 149.4485 | 153.3564 | 142.9431 | 199.6533 | -0.4480 | 0.2041 |
| Tb927.10.4460 | 28.1171 | 35.1545 | 14.0108 | 8.8846 | 11.8101 | 27.1227 | 0.7277 | 0.2038 |
| Tb927.3.3060 | 16.8703 | 97.3509 | 51.3729 | 80.7342 | 90.0012 | 97.1897 | -0.6843 | 0.2032 |
| Tb927.10.1030 | 61.8577 | 21.6335 | 4.6703 | 51.3763 | 51.7202 | 53.7431 | -0.7857 | 0.2032 |

| | | | | | | | | |
|---|---|---|---|---|---|---|---|---|
| Tb927.7.6250 | 245.5563 | 301.5174 | 621.1455 | 251.4735 | 221.5415 | 329.7418 | 0.5341 | 0.2020 |
| Tb927.10.11840 | 89.9748 | 792.3283 | 653.8374 | 300.5321 | 333.1268 | 285.5419 | 0.7401 | 0.2019 |
| Tb927.6.710 | 530.4767 | 571.9367 | 252.1944 | 353.0673 | 364.4847 | 236.8214 | 0.5105 | 0.2013 |
| Tb927.8.2685 | 110.5941 | 244.7294 | 121.4269 | 256.8816 | 274.4834 | 164.2431 | -0.5360 | 0.2011 |
| Tb927.9.6320 | 110.5941 | 347.4887 | 140.1080 | 139.4500 | 152.7170 | 108.2397 | 0.5870 | 0.2011 |
| Tb927.10.8840 | 101.2217 | 352.8971 | 322.2484 | 355.3850 | 475.6627 | 333.7600 | -0.5875 | 0.2010 |
| Tb927.9.10500 | 335.5312 | 536.7822 | 196.1512 | 454.2747 | 495.2105 | 588.1610 | -0.5185 | 0.2008 |
| Tb927.9.13780 | 283.0459 | 206.8707 | 1802.7231 | 392.4687 | 471.5902 | 445.2645 | 0.8045 | 0.2003 |
| Tb927.7.3970 | 228.6861 | 242.0252 | 4.6703 | 324.4820 | 280.1849 | 313.6691 | -0.9409 | 0.2003 |
| Tb927.11.16720 | 101.2217 | 59.4922 | 14.0108 | 58.3295 | 18.7333 | 26.3693 | 0.7810 | 0.2003 |
| Tb927.4.4170 | 749.7903 | 275.8276 | 1508.4963 | 506.8099 | 536.3422 | 576.3576 | 0.6427 | 0.2000 |
| Tb927.9.7110 | 129.3388 | 144.6743 | 667.8482 | 142.5403 | 179.5952 | 246.6157 | 0.7184 | 0.1992 |
| Tb927.4.2940 | 1.8745 | 108.1677 | 37.3621 | 104.6841 | 103.0331 | 83.3772 | -0.9699 | 0.1992 |
| Tb927.7.2770 | 164.9539 | 177.1246 | 9.3405 | 140.6088 | 265.1168 | 230.2919 | -0.8417 | 0.1991 |
| Tb927.11.7010 | 354.2759 | 219.0396 | 60.7135 | 302.4635 | 335.1630 | 360.8827 | -0.6458 | 0.1987 |
| Tb927.2.3910 | 3.7490 | 120.3366 | 32.6919 | 95.0269 | 102.6259 | 102.7147 | -0.9220 | 0.1986 |
| Tb927.3.2840 | 76.8535 | 48.6755 | 172.7999 | 110.0921 | 41.9463 | 24.6113 | 0.7388 | 0.1983 |
| Tb927.8.3800 | 101.2217 | 24.3377 | 14.0108 | 29.7442 | 25.6565 | 28.3784 | 0.7604 | 0.1978 |
| Tb927.11.1980 | 517.3553 | 147.3785 | 23.3513 | 404.0573 | 405.6165 | 441.7486 | -0.8572 | 0.1970 |
| Tb927.11.4780 | 157.4560 | 181.1809 | 700.5401 | 213.6173 | 180.8170 | 257.9169 | 0.6630 | 0.1968 |
| Tb927.3.1740 | 427.3805 | 135.2096 | 9.3405 | 404.4436 | 339.6427 | 347.8236 | -0.9266 | 0.1963 |
| Tb927.10.12320 | 517.3553 | 124.3928 | 186.8107 | 359.2479 | 498.8757 | 416.1327 | -0.6186 | 0.1963 |
| Tb927.5.3830 | 164.9539 | 278.5318 | 252.1944 | 149.1072 | 226.0212 | 123.8101 | 0.4790 | 0.1961 |
| Tb927.1.3220 | 13.1213 | 5.4084 | 14.0108 | 0.3863 | 1.6290 | 12.0545 | 1.1647 | 0.1961 |
| Tb927.11.11700 | 106.8451 | 25.6898 | 14.0108 | 42.8780 | 138.8707 | 78.1034 | -0.8053 | 0.1957 |
| Tb927.10.13740 | 164.9539 | 221.7438 | 392.3024 | 341.4786 | 414.9831 | 326.9793 | -0.4858 | 0.1947 |
| Tb927.11.13410 | 298.0417 | 239.3210 | 144.7783 | 399.0356 | 322.5384 | 236.0680 | -0.4814 | 0.1947 |
| Tb927.9.9200 | 108.7196 | 66.2527 | 4.6703 | 106.6155 | 100.9969 | 111.0022 | -0.8005 | 0.1947 |
| Tb927.8.5010 | 41.2385 | 25.6898 | 32.6919 | 45.5820 | 54.5709 | 40.9352 | -0.5057 | 0.1947 |
| Tb927.5.320 | 14.9958 | 8.1126 | 51.3729 | 9.6572 | 21.1768 | 9.5432 | 0.8013 | 0.1940 |
| Tb927.10.3270 | 123.7154 | 1.3521 | 154.1188 | 73.3947 | 14.6608 | 42.9443 | 1.0828 | 0.1935 |
| Tb927.11.16030 | 179.9497 | 259.6025 | 42.0324 | 188.5086 | 277.3341 | 299.1032 | -0.6540 | 0.1934 |
| Tb927.11.3110 | 118.0920 | 335.3198 | 555.7618 | 176.5336 | 261.4516 | 221.7533 | 0.6073 | 0.1933 |
| Tb927.5.4380 | 421.7571 | 312.3342 | 672.5185 | 801.9340 | 621.4565 | 521.8610 | -0.4730 | 0.1933 |
| Tb927.3.1570 | 176.2007 | 269.0671 | 513.7294 | 484.7915 | 490.7308 | 389.5122 | -0.5176 | 0.1922 |
| Tb927.11.3120 | 134.9623 | 175.7725 | 9.3405 | 226.3648 | 160.4547 | 175.0419 | -0.7951 | 0.1922 |
| Tb927.11.14040 | 153.7070 | 287.9965 | 275.5458 | 335.2980 | 332.3123 | 301.3634 | -0.4366 | 0.1917 |
| Tb927.11.6280 | 414.2592 | 163.6036 | 205.4918 | 178.0788 | 160.0475 | 215.9771 | 0.5016 | 0.1877 |
| Tb927.3.5590 | 292.4182 | 316.3905 | 177.4702 | 420.2814 | 288.7370 | 358.8736 | -0.4340 | 0.1875 |
| Tb927.9.1970 | 198.6944 | 136.5617 | 37.3621 | 208.5955 | 175.5228 | 187.3476 | -0.6005 | 0.1864 |
| Tb927.11.15550 | 314.9119 | 494.8672 | 14.0108 | 637.3753 | 441.4541 | 424.1690 | -0.8617 | 0.1860 |
| Tb927.11.8030 | 59.9832 | 109.5198 | 42.0324 | 98.1172 | 86.7433 | 122.8056 | -0.5143 | 0.1856 |
| Tb927.10.8030 | 52.4853 | 1.3521 | 4.6703 | 43.6505 | 43.1680 | 32.1454 | -0.9959 | 0.1856 |
| Tb927.4.1710 | 65.6067 | 64.9006 | 32.6919 | 37.0837 | 53.3492 | 22.6023 | 0.5568 | 0.1856 |
| Tb927.10.7170 | 269.9245 | 2.7042 | 126.0972 | 66.0553 | 35.4304 | 98.1943 | 0.9962 | 0.1841 |
| Tb927.10.11530 | 376.7696 | 762.5822 | 1060.1506 | 550.0742 | 517.6090 | 505.2860 | 0.4810 | 0.1836 |
| Tb927.6.350 | 309.2885 | 5.4084 | 79.3945 | 258.8130 | 286.7008 | 205.6805 | -0.9287 | 0.1831 |
| Tb927.10.14910 | 511.7319 | 777.4553 | 1611.2422 | 612.2666 | 696.3897 | 721.2631 | 0.5119 | 0.1829 |
| Tb927.4.1640 | 159.3304 | 73.0132 | 4.6703 | 131.3379 | 127.8751 | 163.4897 | -0.8172 | 0.1822 |
| Tb927.9.8100 | 58.1088 | 22.9856 | 4.6703 | 21.2458 | 13.8463 | 17.5795 | 0.7478 | 0.1810 |
| Tb927.11.10410 | 54.3598 | 143.3222 | 18.6811 | 98.8897 | 140.0924 | 110.7511 | -0.6645 | 0.1806 |
| Tb927.7.5900 | 95.5983 | 13.5210 | 42.0324 | 66.0553 | 88.3723 | 86.1397 | -0.6700 | 0.1806 |
| Tb927.11.6220 | 215.5647 | 91.9425 | 4.6703 | 183.4868 | 209.3242 | 171.2749 | -0.8410 | 0.1787 |
| Tb927.10.11880 | 63.7322 | 4.0563 | 51.3729 | 79.9616 | 57.4216 | 63.5375 | -0.7732 | 0.1787 |
| Tb927.7.460 | 819.1459 | 277.1797 | 252.1944 | 718.4958 | 689.0593 | 560.5360 | -0.5426 | 0.1786 |
| Tb927.10.1710 | 539.8490 | 258.2504 | 130.7675 | 552.0056 | 390.9556 | 425.4247 | -0.5532 | 0.1786 |
| Tb927.5.1380 | 511.7319 | 147.3785 | 205.4918 | 233.3180 | 199.5503 | 160.4760 | 0.5456 | 0.1786 |
| Tb927.7.6930 | 97.4727 | 4.0563 | 135.4377 | 146.4032 | 122.5809 | 150.4306 | -0.8400 | 0.1786 |
| Tb927.8.720 | 86.2259 | 86.5342 | 70.0540 | 125.5436 | 88.3723 | 109.9977 | -0.4060 | 0.1786 |
| Tb927.11.4130 | 684.1837 | 728.7798 | 1606.5719 | 632.3535 | 808.3822 | 739.3449 | 0.4670 | 0.1782 |
| Tb927.4.2740 | 1.8745 | 25.6898 | 112.0864 | 27.0402 | 122.9881 | 117.2806 | -0.9711 | 0.1782 |
| Tb927.6.1640 | 5.6234 | 6.7605 | 4.6703 | 1.1589 | 4.0725 | 4.0182 | 0.9116 | 0.1781 |
| Tb927.9.5000 | 624.2005 | 455.6564 | 224.1728 | 255.7227 | 286.7008 | 392.0236 | 0.4854 | 0.1778 |
| Tb927.3.4420 | 93.7238 | 136.5617 | 126.0972 | 183.4868 | 138.4634 | 147.1658 | -0.3979 | 0.1778 |
| Tb927.7.760 | 183.6986 | 59.4922 | 168.1296 | 61.0335 | 102.2186 | 116.7783 | 0.5462 | 0.1778 |
| Tb927.2.3920 | 48.7364 | 79.7737 | 9.3405 | 16.2241 | 42.7608 | 27.6250 | 0.7080 | 0.1776 |
| Tb927.10.10390 | 215.5647 | 262.3066 | 9.3405 | 329.5037 | 259.8226 | 263.1907 | -0.7971 | 0.1773 |
| Tb927.9.14080 | 639.1963 | 544.8947 | 256.8647 | 548.5290 | 738.7432 | 698.6609 | -0.4580 | 0.1772 |
| Tb927.11.16040 | 93.7238 | 419.1498 | 1363.7180 | 472.0440 | 298.1037 | 345.5634 | 0.7466 | 0.1767 |
| Tb927.9.13610 | 942.8613 | 382.6432 | 102.7459 | 800.3888 | 658.1086 | 810.9188 | -0.6646 | 0.1763 |
| Tb927.9.10580 | 305.5396 | 62.1964 | 4.6703 | 282.7629 | 228.4647 | 187.8499 | -0.9002 | 0.1760 |
| Tb927.10.9900 | 882.8781 | 964.0445 | 378.2916 | 949.1097 | 1036.0324 | 1073.1049 | -0.4553 | 0.1758 |
| Tb927.10.3290 | 221.1881 | 77.0695 | 60.7135 | 284.3080 | 121.3591 | 143.1476 | -0.6032 | 0.1751 |
| Tb927.9.5770 | 1.8745 | 1.3521 | 18.6811 | 6.9532 | 0.8145 | 0.7534 | 1.2094 | 0.1733 |
| Tb927.10.6480 | 170.5773 | 93.2946 | 32.6919 | 178.4651 | 95.2954 | 179.8135 | -0.5962 | 0.1728 |
| Tb927.9.14330 | 689.8071 | 1147.9296 | 182.1404 | 935.2034 | 1060.0599 | 1058.0368 | -0.5926 | 0.1720 |
| Tb927.9.9840 | 185.5731 | 21.6335 | 9.3405 | 19.3144 | 76.1549 | 21.0954 | 0.9058 | 0.1702 |

| | | | | | | | | |
|---|---|---|---|---|---|---|---|---|
| Tb927.8.4530 | 71.2301 | 54.0838 | 14.0108 | 69.9181 | 52.9419 | 90.9113 | -0.5795 | 0.1701 |
| Tb927.10.4350 | 382.3931 | 71.6611 | 126.0972 | 256.8816 | 346.5659 | 275.2453 | -0.5959 | 0.1688 |
| Tb927.11.3820 | 153.7070 | 247.4336 | 42.0324 | 222.5019 | 243.1255 | 201.6624 | -0.5748 | 0.1687 |
| Tb927.9.12990 | 106.8451 | 385.3474 | 261.5350 | 494.0624 | 286.7008 | 304.8793 | -0.5256 | 0.1680 |
| Tb927.7.3310 | 104.9706 | 150.0827 | 116.7567 | 95.7994 | 94.4809 | 97.9431 | 0.3724 | 0.1680 |
| Tb927.10.15880 | 35.6150 | 60.8443 | 266.2052 | 98.8897 | 53.3492 | 70.5693 | 0.6812 | 0.1680 |
| Tb927.11.5850 | 56.2343 | 28.3940 | 37.3621 | 59.8746 | 44.3898 | 65.0443 | -0.4727 | 0.1680 |
| Tb927.6.3740 | 37.4895 | 1.3521 | 32.6919 | 42.1054 | 41.9463 | 37.9216 | -0.8022 | 0.1680 |
| Tb927.10.15090 | 46.8619 | 33.8024 | 4.6703 | 48.2860 | 52.1274 | 37.6704 | -0.6352 | 0.1680 |
| Tb927.10.11960 | 3.7490 | 18.9293 | 158.7891 | 105.4566 | 98.5534 | 123.0567 | -0.8847 | 0.1678 |
| Tb927.11.11330 | 108.7196 | 66.2527 | 84.0648 | 40.5602 | 69.6390 | 78.6056 | 0.4543 | 0.1678 |
| Tb927.3.680 | 191.1965 | 78.4216 | 4.6703 | 190.0537 | 152.7170 | 137.1204 | -0.7926 | 0.1675 |
| Tb927.3.1380 | 869.7568 | 328.5594 | 219.5026 | 682.9573 | 704.5346 | 662.9995 | -0.5290 | 0.1674 |
| Tb927.11.11720 | 485.4892 | 575.9929 | 901.3616 | 1053.0212 | 639.7826 | 911.8755 | -0.4115 | 0.1664 |
| Tb927.10.1540 | 88.1004 | 162.2515 | 107.4161 | 124.3848 | 176.3373 | 180.3158 | -0.4203 | 0.1664 |
| Tb927.6.3490 | 20.6192 | 106.8156 | 126.0972 | 38.2425 | 61.4941 | 64.2909 | 0.6157 | 0.1661 |
| Tb927.10.14920 | 3134.1236 | 3219.3409 | 2988.9710 | 3903.0544 | 3905.4838 | 3722.3406 | -0.3035 | 0.1657 |
| Tb927.6.1950 | 481.7403 | 443.4875 | 312.9079 | 310.1893 | 322.1311 | 341.5452 | 0.3507 | 0.1644 |
| Tb927.6.3620 | 63.7322 | 105.4635 | 28.0216 | 32.0619 | 186.1112 | 98.1943 | -0.6613 | 0.1644 |
| Tb927.3.4160 | 138.7112 | 101.4072 | 4.6703 | 128.6339 | 156.3822 | 129.5863 | -0.7412 | 0.1643 |
| Tb927.4.4610 | 181.8242 | 6.7605 | 4.6703 | 128.2476 | 122.1736 | 123.8101 | -0.9420 | 0.1642 |
| Tb927.3.3330 | 14.9958 | 2.7042 | 18.6811 | 10.4298 | 25.6565 | 20.5932 | -0.7279 | 0.1642 |
| Tb927.8.5530 | 153.7070 | 489.4588 | 896.6913 | 280.8314 | 363.2629 | 392.2747 | 0.5671 | 0.1634 |
| Tb927.10.8280 | 80.6025 | 98.7030 | 9.3405 | 125.1573 | 83.0781 | 92.4181 | -0.6418 | 0.1634 |
| Tb927.8.1320 | 335.5312 | 200.1102 | 56.0432 | 162.6273 | 107.1056 | 131.0931 | 0.5715 | 0.1626 |
| Tb927.10.15410 | 3.7490 | 1.3521 | 9.3405 | 13.9064 | 13.0319 | 0.5023 | -1.0764 | 0.1610 |
| Tb927.11.13210 | 356.1504 | 996.4948 | 733.2319 | 407.9202 | 496.8394 | 623.3200 | 0.4490 | 0.1585 |
| Tb927.6.3330 | 472.3679 | 233.9126 | 284.8863 | 222.5019 | 276.9269 | 254.9032 | 0.3952 | 0.1583 |
| Tb927.10.11460 | 9.3724 | 22.9856 | 4.6703 | 16.2241 | 0.4072 | 0.2511 | 1.1739 | 0.1583 |
| Tb927.3.4870 | 67.4811 | 1.3521 | 569.7726 | 98.5035 | 127.0606 | 87.8977 | 1.0194 | 0.1581 |
| Tb927.11.7390 | 52.4853 | 77.0695 | 93.4053 | 49.0586 | 76.1549 | 36.1636 | 0.4551 | 0.1578 |
| Tb927.11.10270 | 114.3430 | 158.1952 | 345.5998 | 303.2361 | 292.4022 | 248.3737 | -0.4630 | 0.1574 |
| Tb927.9.2030 | 1.8745 | 116.2803 | 4.6703 | 44.8094 | 61.0868 | 140.8874 | -0.9817 | 0.1572 |
| Tb927.10.8170 | 103.0962 | 56.7880 | 4.6703 | 101.2075 | 90.0012 | 78.3545 | -0.6840 | 0.1563 |
| Tb927.11.10970 | 58.1088 | 60.8443 | 46.7027 | 98.5035 | 62.3086 | 61.7795 | -0.4122 | 0.1563 |
| Tb927.10.16120 | 224.9371 | 97.3509 | 32.6919 | 197.0069 | 138.8707 | 199.6533 | -0.5794 | 0.1562 |
| Tb927.11.14420 | 650.4431 | 542.1905 | 546.4213 | 736.2650 | 784.7620 | 641.4018 | -0.3136 | 0.1550 |
| Tb927.11.6540 | 245.5563 | 106.8156 | 135.4377 | 255.7227 | 180.0025 | 220.2464 | -0.4247 | 0.1550 |
| Tb927.2.5120 | 3.7490 | 9.4647 | 23.3513 | 5.7943 | 24.4347 | 26.8716 | -0.7498 | 0.1548 |
| Tb927.6.2610 | 95.5983 | 66.2527 | 4.6703 | 42.8780 | 42.3535 | 17.8307 | 0.7192 | 0.1547 |
| Tb927.11.7210 | 1430.2251 | 1352.0961 | 3750.2245 | 1650.2225 | 1527.1704 | 1586.6785 | 0.4540 | 0.1543 |
| Tb927.10.12200 | 976.6019 | 609.7953 | 551.0915 | 909.7084 | 878.8357 | 953.3130 | -0.3575 | 0.1540 |
| Tb927.11.7290 | 86.2259 | 64.9006 | 200.8215 | 150.2661 | 183.2604 | 145.1567 | -0.4685 | 0.1534 |
| Tb927.4.2520 | 9.3724 | 1.3521 | 88.7351 | 16.6104 | 17.9188 | 16.5750 | 0.9034 | 0.1533 |
| Tb927.7.4060 | 114.3430 | 113.5761 | 9.3405 | 143.6992 | 118.1012 | 112.2579 | -0.6334 | 0.1521 |
| Tb927.9.12310 | 41.2385 | 1.3521 | 14.0108 | 31.2893 | 22.3985 | 44.2000 | -0.7878 | 0.1511 |
| Tb927.4.890 | 103.0962 | 216.3354 | 46.7027 | 97.7309 | 90.4085 | 71.5738 | 0.5139 | 0.1500 |
| Tb927.10.14450 | 106.8451 | 250.1378 | 14.0108 | 234.8631 | 191.8126 | 168.7635 | -0.6674 | 0.1498 |
| Tb927.11.890 | 179.9497 | 4.0563 | 4.6703 | 115.8864 | 123.8026 | 120.7965 | -0.9233 | 0.1498 |
| Tb927.5.293b | 73.1046 | 9.4647 | 168.1296 | 133.6557 | 122.1736 | 138.3760 | -0.6774 | 0.1492 |
| Tb927.10.4880 | 318.6609 | 547.5989 | 163.4593 | 484.0189 | 419.4628 | 508.0485 | -0.4479 | 0.1492 |
| Tb927.10.12260 | 329.9077 | 51.3797 | 340.9295 | 304.3950 | 377.9238 | 383.7361 | -0.5675 | 0.1487 |
| Tb927.3.1070 | 399.2634 | 175.7725 | 172.7999 | 290.8749 | 407.2454 | 309.9021 | -0.4265 | 0.1487 |
| Tb927.3.2380 | 16.8703 | 170.3641 | 4.6703 | 87.3011 | 133.1693 | 120.5454 | -0.8071 | 0.1482 |
| Tb927.10.9050 | 277.4224 | 70.3090 | 4.6703 | 212.0721 | 185.2967 | 210.9544 | -0.7782 | 0.1478 |
| Tb927.11.2050 | 69.3556 | 98.7030 | 9.3405 | 104.6841 | 100.1824 | 69.3136 | -0.5949 | 0.1464 |
| Tb927.8.7740 | 5.6234 | 196.0539 | 593.1239 | 585.2264 | 395.4353 | 429.4429 | -0.8326 | 0.1464 |
| Tb927.8.2500 | 29.9916 | 1.3521 | 177.4702 | 34.7659 | 47.2405 | 29.1318 | 0.8854 | 0.1464 |
| Tb927.5.4240 | 1.8745 | 12.1689 | 9.3405 | 4.2492 | 6.1087 | 3.5159 | 0.7517 | 0.1462 |
| Tb927.7.2790 | 121.8409 | 516.5007 | 672.5185 | 242.2026 | 345.3441 | 322.2077 | 0.5237 | 0.1454 |
| Tb927.9.1470 | 50.6108 | 1.3521 | 9.3405 | 18.9281 | 3.2580 | 11.0500 | 0.8976 | 0.1454 |
| Tb927.11.7950 | 67.4811 | 20.2814 | 354.9403 | 68.3730 | 110.3635 | 90.1579 | 0.7029 | 0.1441 |
| Tb927.11.10960 | 1.8745 | 1.3521 | 14.0108 | 10.0435 | 1.2217 | 17.8307 | -0.9757 | 0.1441 |
| Tb927.8.8070 | 9.3724 | 411.0372 | 37.3621 | 346.1141 | 179.1880 | 289.3089 | -0.8238 | 0.1438 |
| Tb927.6.3110 | 277.4224 | 1.3521 | 4.6703 | 178.4651 | 197.5140 | 196.3885 | -1.0080 | 0.1423 |
| Tb927.11.11290 | 125.5899 | 66.2527 | 56.0432 | 40.5602 | 70.0462 | 73.5829 | 0.4399 | 0.1423 |
| Tb927.5.2570 | 13.1213 | 97.3509 | 4.6703 | 71.8496 | 61.9013 | 61.2772 | -0.7202 | 0.1418 |
| Tb927.3.4770 | 99.3472 | 21.6335 | 56.0432 | 95.7994 | 78.5984 | 75.0897 | -0.4986 | 0.1397 |
| Tb927.7.5700 | 217.4392 | 87.8862 | 116.7567 | 127.0888 | 204.8445 | 237.5748 | -0.4299 | 0.1396 |
| Tb927.11.16990 | 93.7238 | 20.2814 | 4.6703 | 61.4198 | 83.0781 | 48.9716 | -0.6765 | 0.1382 |
| Tb927.2.5130 | 1.8745 | 1.3521 | 28.0216 | 38.6288 | 13.4391 | 2.7625 | -0.9529 | 0.1382 |
| Tb927.11.4610 | 24.3682 | 77.0695 | 9.3405 | 52.9215 | 50.0912 | 67.5556 | -0.5738 | 0.1371 |
| Tb927.8.4990 | 43.1129 | 21.6335 | 42.0324 | 49.0586 | 48.4622 | 41.6886 | -0.4092 | 0.1361 |
| Tb927.3.4250 | 704.8029 | 700.3858 | 102.7459 | 724.2901 | 768.4721 | 691.1268 | -0.5301 | 0.1354 |
| Tb927.3.4380 | 451.7487 | 248.7857 | 807.9562 | 292.4201 | 488.6945 | 332.7555 | 0.4324 | 0.1352 |
| Tb927.5.2440 | 1402.1079 | 1060.0434 | 2008.2149 | 1112.8959 | 1217.2566 | 1226.2980 | 0.3282 | 0.1350 |
| Tb927.8.2170 | 69.3556 | 2.7042 | 18.6811 | 46.3546 | 49.2767 | 52.4875 | -0.6988 | 0.1350 |

| | | | | | | | | |
|---|---|---|---|---|---|---|---|---|
| Tb927.8.5020 | 221.1881 | 77.0695 | 9.3405 | 152.9701 | 147.0156 | 186.0919 | -0.6470 | 0.1349 |
| Tb927.11.2880 | 176.2007 | 10.8168 | 9.3405 | 158.3781 | 64.3448 | 112.7602 | -0.7607 | 0.1346 |
| Tb927.11.7800 | 127.4644 | 124.3928 | 4.6703 | 183.1005 | 97.3317 | 129.8374 | -0.6593 | 0.1344 |
| Tb927.11.14290 | 99.3472 | 185.2372 | 4.6703 | 51.7626 | 45.2042 | 84.1306 | 0.6912 | 0.1344 |
| Tb927.6.3660 | 37.4895 | 39.2108 | 18.6811 | 40.5602 | 48.8695 | 40.9352 | -0.4033 | 0.1334 |
| Tb927.7.610 | 232.4350 | 116.2803 | 4.6703 | 224.8196 | 158.0112 | 190.1101 | -0.6860 | 0.1327 |
| Tb927.10.10870 | 232.4350 | 55.4359 | 172.7999 | 94.6406 | 100.1824 | 138.6272 | 0.4609 | 0.1327 |
| Tb927.11.4320 | 99.3472 | 297.4611 | 37.3621 | 132.4968 | 61.0868 | 103.2170 | 0.5620 | 0.1327 |
| Tb927.10.8950 | 54.3598 | 9.4647 | 4.6703 | 3.0903 | 25.2492 | 12.8079 | 0.7660 | 0.1327 |
| Tb927.9.2885 | 239.9329 | 252.8420 | 378.2916 | 236.4083 | 243.5328 | 220.2464 | 0.3076 | 0.1312 |
| Tb927.10.1630 | 179.9497 | 47.3234 | 4.6703 | 35.1522 | 76.5621 | 31.8943 | 0.7062 | 0.1310 |
| Tb927.10.8810 | 477.9913 | 202.8144 | 4.6703 | 348.0455 | 411.7251 | 384.9918 | -0.7349 | 0.1303 |
| Tb927.11.4720 | 65.6067 | 1.3521 | 191.4810 | 98.5035 | 11.4029 | 31.1409 | 0.8596 | 0.1300 |
| Tb927.7.2290 | 1.8745 | 143.3222 | 51.3729 | 57.9432 | 33.8014 | 26.1182 | 0.7459 | 0.1279 |
| Tb927.11.10610 | 3.7490 | 146.0264 | 4.6703 | 97.7309 | 81.0418 | 94.6783 | -0.8014 | 0.1274 |
| Tb927.8.2350 | 185.5731 | 123.0407 | 4.6703 | 128.6339 | 199.9575 | 167.2567 | -0.6488 | 0.1272 |
| Tb927.10.5310 | 3.7490 | 59.4922 | 60.7135 | 46.3546 | 67.6027 | 73.3318 | -0.6103 | 0.1271 |
| Tb927.10.13240 | 103.0962 | 43.2671 | 154.1188 | 92.7091 | 64.7520 | 62.5329 | 0.4286 | 0.1271 |
| Tb927.11.1820 | 50.6108 | 148.7306 | 18.6811 | 104.6841 | 132.3548 | 83.1261 | -0.5270 | 0.1263 |
| Tb927.8.630 | 50.6108 | 327.2073 | 256.8647 | 296.2829 | 272.8544 | 319.9475 | -0.4876 | 0.1263 |
| Tb927.1.2970 | 29.9916 | 68.9569 | 93.4053 | 82.6656 | 77.3766 | 89.4045 | -0.3996 | 0.1258 |
| Tb927.11.11320 | 279.2969 | 135.2096 | 9.3405 | 265.7662 | 196.2923 | 196.3885 | -0.6255 | 0.1251 |
| Tb927.5.1540 | 487.3637 | 1821.2735 | 1597.2314 | 946.0194 | 938.2935 | 1050.0004 | 0.4122 | 0.1248 |
| Tb927.8.6250 | 108.7196 | 121.6887 | 9.3405 | 60.6472 | 22.8057 | 76.3454 | 0.6040 | 0.1248 |
| Tb927.11.2910 | 89.9748 | 113.5761 | 144.7783 | 116.2727 | 201.5865 | 121.8011 | -0.3458 | 0.1244 |
| Tb927.11.14470 | 496.7361 | 405.6288 | 4.6703 | 387.8332 | 639.3753 | 476.9076 | -0.7257 | 0.1244 |
| Tb927.10.6460 | 13.1213 | 400.2205 | 84.0648 | 325.2545 | 231.7227 | 233.8078 | -0.6626 | 0.1242 |
| Tb927.4.3070 | 50.6108 | 50.0276 | 4.6703 | 33.9933 | 24.8420 | 14.5659 | 0.5672 | 0.1242 |
| Tb927.10.13810 | 577.3386 | 931.5942 | 775.2643 | 611.8803 | 552.6321 | 699.9166 | 0.2931 | 0.1241 |
| Tb927.3.1410 | 56.2343 | 83.8300 | 4.6703 | 28.9716 | 118.5084 | 80.3636 | -0.6236 | 0.1241 |
| Tb927.11.14460 | 228.6861 | 83.8300 | 32.6919 | 195.8480 | 124.6171 | 171.2749 | -0.4973 | 0.1223 |
| Tb927.4.3610 | 9.3724 | 4.0563 | 18.6811 | 22.0184 | 15.4753 | 7.0318 | -0.5910 | 0.1222 |
| Tb927.1.2430 | 5.6234 | 1.3521 | 4.6703 | 6.9532 | 4.8869 | 6.0273 | -0.7028 | 0.1222 |
| Tb927.6.1280 | 747.9159 | 201.4623 | 392.3024 | 604.1545 | 597.0218 | 567.5678 | -0.3985 | 0.1207 |
| Tb927.10.15310 | 127.4644 | 16.2252 | 4.6703 | 76.4850 | 61.0868 | 100.2033 | -0.6614 | 0.1199 |
| Tb927.11.10150 | 146.2091 | 757.1738 | 298.8971 | 594.4973 | 445.9338 | 605.9916 | -0.4506 | 0.1195 |
| Tb927.2.2180 | 11.2469 | 228.5042 | 102.7459 | 83.0519 | 200.3648 | 241.8442 | -0.6133 | 0.1195 |
| Tb927.9.2811 | 211.8158 | 350.1929 | 289.5566 | 239.4986 | 235.3879 | 222.0044 | 0.2899 | 0.1195 |
| Tb927.8.7370 | 52.4853 | 68.9569 | 247.5242 | 38.2425 | 112.8070 | 104.4727 | 0.5104 | 0.1195 |
| Tb927.8.1260 | 41.2385 | 70.3090 | 18.6811 | 62.9650 | 35.4304 | 84.6329 | -0.4531 | 0.1195 |
| Tb927.6.1650 | 3.7490 | 6.7605 | 9.3405 | 2.3177 | 4.8869 | 5.0227 | 0.6287 | 0.1195 |
| Tb927.8.1010 | 163.0794 | 18.9293 | 135.4377 | 117.4316 | 148.2373 | 183.8317 | -0.5108 | 0.1184 |
| Tb927.3.4520 | 483.6148 | 527.3175 | 168.1296 | 480.5423 | 547.3379 | 506.2906 | -0.3734 | 0.1181 |
| Tb927.11.7420 | 256.8032 | 93.2946 | 4.6703 | 149.1072 | 243.1255 | 166.2522 | -0.6445 | 0.1174 |
| Tb927.11.270 | 369.2717 | 150.0827 | 4.6703 | 197.3932 | 310.7283 | 328.7373 | -0.6688 | 0.1172 |
| Tb927.11.13660 | 288.6693 | 146.0264 | 18.6811 | 201.2561 | 199.9575 | 263.1907 | -0.5409 | 0.1172 |
| Tb927.3.5230 | 69.3556 | 500.2756 | 74.7243 | 319.4602 | 294.8457 | 322.4589 | -0.5318 | 0.1169 |
| Tb927.7.4100 | 142.4602 | 209.5749 | 242.8539 | 193.9166 | 259.4153 | 277.2544 | -0.3027 | 0.1164 |
| Tb927.9.2861 | 200.5689 | 338.0240 | 303.5674 | 242.9752 | 218.6908 | 228.0317 | 0.2872 | 0.1164 |
| Tb927.9.6150 | 114.3430 | 14.8731 | 37.3621 | 79.1890 | 90.0012 | 67.8068 | -0.5020 | 0.1160 |
| Tb927.9.13280 | 228.6861 | 44.6192 | 4.6703 | 180.3965 | 143.3504 | 116.0249 | -0.6503 | 0.1159 |
| Tb927.10.11270 | 67.4811 | 21.6335 | 60.7135 | 67.6004 | 61.0868 | 65.0443 | -0.3925 | 0.1159 |
| Tb927.11.4740 | 303.6651 | 189.2935 | 18.6811 | 285.8532 | 195.4778 | 268.2135 | -0.5413 | 0.1158 |
| Tb927.9.13655 | 44.9874 | 1.3521 | 4.6703 | 0.3863 | 13.4391 | 14.0636 | 0.8892 | 0.1157 |
| Tb927.8.6120 | 258.6777 | 148.7306 | 4.6703 | 149.8798 | 253.7139 | 238.3282 | -0.6301 | 0.1156 |
| Tb927.11.10540 | 224.9371 | 217.6875 | 51.3729 | 91.5503 | 108.7345 | 168.7635 | 0.4328 | 0.1156 |
| Tb927.1.730 | 67.4811 | 120.3366 | 23.3513 | 59.4884 | 37.8738 | 61.2772 | 0.4412 | 0.1156 |
| Tb927.9.4930 | 290.5438 | 79.7737 | 102.7459 | 191.2126 | 231.3154 | 206.6851 | -0.4065 | 0.1156 |
| Tb927.10.8350 | 179.9497 | 77.0695 | 60.7135 | 98.1172 | 74.5259 | 73.0806 | 0.3829 | 0.1153 |
| Tb927.7.4070 | 140.5857 | 104.1114 | 4.6703 | 156.4467 | 115.6577 | 104.4727 | -0.5763 | 0.1151 |
| Tb927.8.7530 | 138.7112 | 117.6324 | 70.0540 | 137.9048 | 136.4272 | 134.6090 | -0.3079 | 0.1150 |
| Tb927.7.1310 | 129.3388 | 170.3641 | 4.6703 | 123.2259 | 173.0793 | 166.2522 | -0.5882 | 0.1141 |
| Tb927.11.6380 | 258.6777 | 144.6743 | 23.3513 | 164.1724 | 197.5140 | 245.6112 | -0.4972 | 0.1136 |
| Tb927.11.14690 | 328.0333 | 56.7880 | 219.5026 | 257.2678 | 285.8863 | 268.2135 | -0.4281 | 0.1119 |
| Tb927.9.2845 | 226.8116 | 320.4468 | 261.5350 | 229.0688 | 224.3922 | 223.5112 | 0.2585 | 0.1119 |
| Tb927.9.12830 | 121.8409 | 343.4324 | 14.0108 | 224.0471 | 180.4097 | 311.4089 | -0.5681 | 0.1118 |
| Tb927.4.4770 | 601.7067 | 132.5054 | 4.6703 | 137.9048 | 179.1880 | 142.8965 | 0.6876 | 0.1118 |
| Tb927.11.10120 | 148.0836 | 156.8431 | 4.6703 | 170.7393 | 168.5996 | 127.3260 | -0.5769 | 0.1118 |
| Tb927.11.9350 | 119.9665 | 17.5772 | 126.0972 | 110.4784 | 136.4272 | 113.7647 | -0.4673 | 0.1118 |
| Tb927.9.10170 | 95.5983 | 48.6755 | 135.4377 | 83.0519 | 72.4897 | 60.0215 | 0.3534 | 0.1118 |
| Tb927.1.870 | 174.3263 | 71.6611 | 242.8539 | 162.6273 | 207.6952 | 256.9123 | -0.3729 | 0.1115 |
| Tb927.9.15240 | 3.7490 | 2.7042 | 65.3837 | 12.3612 | 9.3666 | 19.8398 | 0.7052 | 0.1115 |
| Tb927.9.14160 | 110.5941 | 63.5485 | 4.6703 | 84.2108 | 83.4853 | 95.6829 | -0.5330 | 0.1114 |
| Tb927.4.2300 | 275.5479 | 386.6995 | 74.7243 | 259.5856 | 352.2673 | 374.9463 | -0.4118 | 0.1110 |
| Tb927.10.1800 | 1.8745 | 124.3928 | 144.7783 | 135.9734 | 157.6040 | 124.8147 | -0.6333 | 0.1088 |
| Tb927.10.7110 | 744.1669 | 255.5462 | 247.5242 | 474.3617 | 467.9250 | 676.8120 | -0.3738 | 0.1085 |
| Tb927.5.2810 | 1111.5642 | 1449.4470 | 667.8482 | 1522.7475 | 1250.6507 | 1196.4128 | -0.2958 | 0.1084 |

| | | | | | | | | |
|---|---|---|---|---|---|---|---|---|
| Tb927.8.4440 | 20.6192 | 162.2515 | 312.9079 | 176.9199 | 217.0618 | 310.9066 | -0.5176 | 0.1084 |
| Tb927.10.6510 | 52.4853 | 2.7042 | 186.8107 | 168.4216 | 98.5534 | 104.4727 | -0.6400 | 0.1082 |
| Tb927.8.4140 | 103.0962 | 196.0539 | 93.4053 | 113.5687 | 108.3273 | 97.1897 | 0.3126 | 0.1078 |
| Tb927.4.4540 | 59.9832 | 45.9713 | 60.7135 | 57.9432 | 65.9738 | 78.6056 | -0.2932 | 0.1078 |
| Tb927.7.3540 | 1.8745 | 163.6036 | 4.6703 | 95.4131 | 85.1143 | 107.7374 | -0.7420 | 0.1074 |
| Tb927.3.3980 | 258.6777 | 306.9258 | 28.0216 | 247.9969 | 258.6009 | 324.7191 | -0.4760 | 0.1073 |
| Tb927.11.9890 | 494.8616 | 210.9270 | 28.0216 | 277.7411 | 419.0556 | 356.8645 | -0.5158 | 0.1067 |
| Tb927.7.1030 | 3.7490 | 86.5342 | 18.6811 | 14.2927 | 24.0275 | 34.9079 | 0.5975 | 0.1060 |
| Tb927.11.9570 | 163.0794 | 194.7018 | 242.8539 | 273.1056 | 234.1661 | 208.4430 | -0.2599 | 0.1059 |
| Tb927.7.2520 | 84.3514 | 73.0132 | 23.3513 | 40.9465 | 105.0693 | 98.4454 | -0.4091 | 0.1056 |
| Tb927.9.2875 | 198.6944 | 297.4611 | 317.5782 | 226.3648 | 223.9850 | 228.5339 | 0.2576 | 0.1054 |
| Tb927.10.6570 | 33.7406 | 114.9282 | 88.7351 | 108.5469 | 85.9288 | 109.7465 | -0.3591 | 0.1052 |
| Tb927.10.15490 | 78.7280 | 228.5042 | 116.7567 | 211.2996 | 162.0837 | 166.0010 | -0.3393 | 0.1050 |
| Tb927.10.3140 | 164.9539 | 339.3761 | 56.0432 | 231.0003 | 250.4559 | 266.7066 | -0.4047 | 0.1045 |
| Tb927.5.1090 | 133.0878 | 164.9557 | 205.4918 | 132.4968 | 157.6040 | 127.8283 | 0.2605 | 0.1040 |
| Tb927.9.6250 | 95.5983 | 81.1258 | 336.2592 | 143.6992 | 131.1330 | 109.7465 | 0.3981 | 0.1038 |
| Tb927.5.3570 | 155.5815 | 795.0325 | 597.7942 | 420.6677 | 390.5484 | 374.1929 | 0.3851 | 0.1027 |
| Tb927.9.9390 | 1.8745 | 47.3234 | 14.0108 | 18.5418 | 16.2898 | 8.0364 | 0.5939 | 0.1022 |
| Tb927.6.2830 | 382.3931 | 493.5151 | 779.9346 | 466.2497 | 460.5946 | 437.4792 | 0.2748 | 0.1022 |
| Tb927.10.9466 | 56.2343 | 13.5210 | 18.6811 | 23.1773 | 27.6927 | 15.3193 | 0.4366 | 0.1021 |
| Tb927.6.4520 | 78.7280 | 489.4588 | 9.3405 | 232.9317 | 353.4890 | 295.0850 | -0.6024 | 0.1017 |
| Tb927.10.12250 | 172.4518 | 52.7317 | 60.7135 | 104.6841 | 111.9925 | 154.9510 | -0.3701 | 0.1017 |
| Tb927.11.6090 | 269.9245 | 210.9270 | 186.8107 | 159.9233 | 238.2386 | 158.4669 | 0.2667 | 0.1015 |
| Tb927.10.680 | 539.8490 | 333.9677 | 490.3780 | 346.5004 | 336.3847 | 455.8122 | 0.2587 | 0.1011 |
| Tb927.9.10660 | 84.3514 | 48.6755 | 9.3405 | 25.1087 | 24.0275 | 55.7522 | 0.4694 | 0.1011 |
| Tb927.2.650 | 1.8745 | 5.4084 | 9.3405 | 13.5201 | 1.6290 | 9.0409 | -0.6462 | 0.1011 |
| Tb927.10.8090 | 367.3973 | 461.0648 | 1583.2206 | 687.2064 | 566.0712 | 588.1610 | 0.3854 | 0.1009 |
| Tb927.4.4910 | 1.8745 | 78.4216 | 4.6703 | 55.2392 | 26.8782 | 54.9988 | -0.6524 | 0.1001 |
| Tb927.8.2140 | 46.8619 | 152.7869 | 116.7567 | 74.5536 | 169.8213 | 164.7453 | -0.3714 | 0.0998 |
| Tb927.3.5620 | 170.5773 | 70.3090 | 37.3621 | 96.1857 | 142.5359 | 127.0749 | -0.3784 | 0.0995 |
| Tb927.3.5370 | 477.9913 | 412.3893 | 523.0699 | 399.8081 | 446.7482 | 360.6316 | 0.2254 | 0.0989 |
| Tb927.3.3900 | 268.0500 | 588.1618 | 289.5566 | 300.5321 | 352.2673 | 285.5419 | 0.2925 | 0.0989 |
| Tb927.4.5140 | 33.7406 | 31.0982 | 9.3405 | 44.0368 | 32.5796 | 24.3602 | -0.3821 | 0.0989 |
| Tb927.9.3460 | 88.1004 | 52.7317 | 42.0324 | 59.1021 | 55.7926 | 32.8988 | 0.3247 | 0.0984 |
| Tb927.9.3820 | 659.8155 | 968.1008 | 896.6913 | 704.5894 | 773.7663 | 675.8075 | 0.2286 | 0.0972 |
| Tb927.3.1860 | 836.0162 | 590.8660 | 1246.9613 | 1108.2604 | 1056.8019 | 1036.4391 | -0.2628 | 0.0964 |
| Tb927.7.2320 | 247.4308 | 110.8719 | 135.4377 | 132.1105 | 236.6096 | 244.6067 | -0.3104 | 0.0951 |
| Tb927.5.3090 | 367.3973 | 187.9414 | 144.7783 | 315.9836 | 304.2123 | 242.8487 | -0.2954 | 0.0946 |
| Tb927.2.4780 | 164.9539 | 169.0120 | 4.6703 | 154.5152 | 119.7302 | 214.9726 | -0.5177 | 0.0946 |
| Tb927.11.2230 | 219.3137 | 2.7042 | 107.4161 | 162.6273 | 141.7214 | 185.0874 | -0.5730 | 0.0946 |
| Tb927.3.5430 | 41.2385 | 86.5342 | 130.7675 | 62.5787 | 134.3910 | 127.8283 | -0.3479 | 0.0946 |
| Tb927.10.8150 | 166.8283 | 60.8443 | 28.0216 | 75.7125 | 62.3086 | 59.5193 | 0.3897 | 0.0946 |
| Tb927.3.2475 | 35.6150 | 44.6192 | 32.6919 | 1.1589 | 36.6521 | 39.1772 | 0.5569 | 0.0946 |
| Tb927.5.4330 | 329.9077 | 137.9138 | 359.6106 | 281.2177 | 377.5165 | 353.0975 | -0.2966 | 0.0943 |
| Tb927.4.3880 | 243.6819 | 146.0264 | 513.7294 | 298.2144 | 193.8488 | 221.2510 | 0.3316 | 0.0941 |
| Tb927.11.1340 | 296.1672 | 166.3078 | 200.8215 | 225.5922 | 270.0037 | 296.0896 | -0.2543 | 0.0940 |
| Tb927.4.840 | 183.6986 | 425.9103 | 14.0108 | 190.0537 | 143.3504 | 107.7374 | 0.5075 | 0.0936 |
| Tb927.10.6920 | 76.8535 | 223.0959 | 247.5242 | 146.7895 | 132.7620 | 157.9647 | 0.3170 | 0.0934 |
| Tb927.11.9670 | 187.4476 | 89.2383 | 9.3405 | 109.3195 | 171.4503 | 118.7874 | -0.4667 | 0.0929 |
| Tb927.6.2120 | 170.5773 | 1.3521 | 23.3513 | 146.4032 | 71.2680 | 85.1352 | -0.6263 | 0.0929 |
| Tb927.10.2330 | 519.2298 | 167.6599 | 448.3456 | 322.5505 | 315.6152 | 278.7612 | 0.3051 | 0.0927 |
| Tb927.6.4130 | 106.8451 | 56.7880 | 14.0108 | 94.2543 | 58.6433 | 84.8840 | -0.3929 | 0.0919 |
| Tb927.3.3740 | 74.9790 | 25.6898 | 4.6703 | 73.3947 | 37.4666 | 38.1727 | -0.4649 | 0.0918 |
| Tb927.2.3275 | 9.3724 | 2.7042 | 4.6703 | 6.5669 | 3.6652 | 0.2511 | 0.6910 | 0.0917 |
| Tb927.11.3510 | 687.9326 | 201.4623 | 28.0216 | 534.2364 | 395.8426 | 361.8873 | -0.4897 | 0.0916 |
| Tb927.9.4900 | 701.0540 | 755.8217 | 2162.3337 | 863.7401 | 1051.5077 | 981.1891 | 0.3188 | 0.0915 |
| Tb927.6.3760 | 138.7112 | 16.2252 | 294.2268 | 229.4551 | 195.8851 | 185.5896 | -0.4568 | 0.0903 |
| Tb927.1.1890 | 521.1043 | 213.6312 | 1298.3343 | 652.8268 | 568.5146 | 339.2850 | 0.3777 | 0.0893 |
| Tb927.1.2370 | 80.6025 | 41.9150 | 18.6811 | 80.7342 | 53.7564 | 49.2227 | -0.3477 | 0.0891 |
| Tb927.11.8990 | 46.8619 | 120.3366 | 9.3405 | 128.2476 | 33.8014 | 86.1397 | -0.4643 | 0.0890 |
| Tb927.10.10720 | 61.8577 | 47.3234 | 214.8323 | 58.7158 | 103.0331 | 84.3818 | 0.3706 | 0.0890 |
| Tb927.6.1430 | 59.9832 | 144.6743 | 23.3513 | 108.5469 | 107.5128 | 83.8795 | -0.3678 | 0.0887 |
| Tb927.9.9580 | 151.8325 | 228.5042 | 4.6703 | 188.1223 | 194.6633 | 164.7453 | -0.4960 | 0.0884 |
| Tb927.11.15090 | 348.6525 | 458.3606 | 312.9079 | 403.6710 | 427.6077 | 473.1406 | -0.2161 | 0.0883 |
| Tb927.9.8510 | 178.0752 | 25.6898 | 4.6703 | 88.8463 | 112.3997 | 100.4545 | -0.5191 | 0.0882 |
| Tb927.11.11640 | 329.9077 | 36.5066 | 51.3729 | 64.5101 | 143.7576 | 98.9477 | 0.4494 | 0.0874 |
| Tb927.11.16230 | 418.0081 | 25.6898 | 4.6703 | 170.3530 | 257.3791 | 251.6385 | -0.5944 | 0.0868 |
| Tb927.11.12045 | 18.7448 | 25.6898 | 14.0108 | 11.2024 | 15.8826 | 51.9852 | -0.4108 | 0.0851 |
| Tb927.11.10690 | 112.4686 | 120.3366 | 9.3405 | 69.1456 | 67.6027 | 48.2181 | 0.4113 | 0.0848 |
| Tb927.8.2750 | 13.1213 | 175.7725 | 14.0108 | 95.7994 | 136.0200 | 58.0125 | -0.4935 | 0.0837 |
| Tb927.10.9950 | 74.9790 | 1.3521 | 37.3621 | 65.2827 | 50.9057 | 44.7022 | -0.5065 | 0.0837 |
| Tb927.10.10160 | 140.5857 | 67.6048 | 4.6703 | 93.4817 | 98.1462 | 101.4590 | -0.4413 | 0.0828 |
| Tb927.11.8940 | 123.7154 | 206.8707 | 373.6214 | 98.8897 | 210.5459 | 253.8987 | 0.3134 | 0.0822 |
| Tb927.4.5070 | 29.9916 | 75.7174 | 275.5458 | 208.9818 | 129.5040 | 155.9556 | -0.3948 | 0.0822 |
| Tb927.11.710 | 303.6651 | 5.4084 | 420.3240 | 254.1775 | 391.3629 | 393.5304 | -0.5150 | 0.0815 |
| Tb927.3.2500 | 110.5941 | 128.4491 | 4.6703 | 91.1640 | 135.6127 | 107.7374 | -0.4368 | 0.0811 |
| Tb927.10.10170 | 170.5773 | 102.7593 | 4.6703 | 120.5219 | 126.2461 | 135.6135 | -0.4444 | 0.0799 |

| | | | | | | | | |
|---|---|---|---|---|---|---|---|---|
| Tb927.4.4480 | 174.3263 | 1.3521 | 4.6703 | 154.9015 | 64.3448 | 61.0261 | -0.6267 | 0.0796 |
| Tb927.8.1120 | 1.8745 | 70.3090 | 4.6703 | 51.3763 | 15.8826 | 48.9716 | -0.5569 | 0.0795 |
| Tb927.8.7940 | 89.9748 | 81.1258 | 112.0864 | 102.7526 | 103.4403 | 118.5363 | -0.2116 | 0.0783 |
| Tb927.10.3580 | 95.5983 | 56.7880 | 18.6811 | 45.5820 | 58.6433 | 35.1591 | 0.3257 | 0.0780 |
| Tb927.1.1840 | 20.6192 | 275.8276 | 882.6805 | 301.6910 | 241.4965 | 307.3907 | 0.4667 | 0.0772 |
| Tb927.8.1280 | 215.5647 | 367.7701 | 1195.5884 | 543.8936 | 404.8020 | 460.8349 | 0.3310 | 0.0765 |
| Tb927.10.5510 | 215.5647 | 332.6156 | 9.3405 | 241.8163 | 256.1574 | 261.6839 | -0.4376 | 0.0765 |
| Tb927.1.40 | 258.6777 | 50.0276 | 186.8107 | 263.8347 | 206.4734 | 147.6681 | -0.3228 | 0.0765 |
| Tb927.11.14180 | 148.0836 | 233.9126 | 168.1296 | 186.1908 | 200.7720 | 253.1453 | -0.2144 | 0.0765 |
| Tb927.11.5140 | 138.7112 | 213.6312 | 854.6589 | 319.4602 | 353.0818 | 272.9850 | 0.3451 | 0.0760 |
| Tb927.10.4440 | 20.6192 | 136.5617 | 46.7027 | 101.5938 | 81.4491 | 79.1079 | -0.3460 | 0.0756 |
| Tb927.1.4650 | 67.4811 | 48.6755 | 9.3405 | 32.4482 | 46.0187 | 86.6420 | -0.3603 | 0.0750 |
| Tb927.3.5400 | 262.4266 | 6.7605 | 88.7351 | 171.5119 | 185.2967 | 132.0976 | -0.4490 | 0.0749 |
| Tb927.4.830 | 29.9916 | 247.4336 | 149.4485 | 126.3162 | 96.9244 | 114.0158 | 0.3414 | 0.0738 |
| Tb927.8.8020 | 33.7406 | 2.7042 | 46.7027 | 33.2208 | 35.8376 | 37.1682 | -0.4031 | 0.0737 |
| Tb927.5.3840 | 224.9371 | 74.3653 | 23.3513 | 200.8698 | 88.3723 | 130.8420 | -0.3680 | 0.0736 |
| Tb927.8.6570 | 547.3469 | 297.4611 | 121.4269 | 383.5840 | 422.7208 | 374.6952 | -0.2834 | 0.0734 |
| Tb927.4.650 | 123.7154 | 50.0276 | 65.3837 | 112.4098 | 83.8926 | 89.1533 | -0.2506 | 0.0720 |
| Tb927.8.3200 | 151.8325 | 146.0264 | 9.3405 | 115.1138 | 116.0650 | 173.0328 | -0.3795 | 0.0718 |
| Tb927.7.2710 | 1199.6645 | 187.9414 | 2115.6310 | 805.7969 | 977.3891 | 961.8516 | 0.3501 | 0.0712 |
| Tb927.7.820 | 442.3763 | 646.3019 | 14.0108 | 201.2561 | 356.3398 | 261.4328 | 0.4331 | 0.0704 |
| Tb927.5.1310 | 78.7280 | 10.8168 | 378.2916 | 225.5922 | 258.6009 | 143.3988 | -0.4373 | 0.0704 |
| Tb927.11.15800 | 809.7736 | 1023.5368 | 910.7021 | 1092.0363 | 1042.1411 | 948.5414 | -0.1676 | 0.0695 |
| Tb927.11.605 | 232.4350 | 352.8971 | 121.4269 | 227.9099 | 179.1880 | 195.8862 | 0.2393 | 0.0695 |
| Tb927.11.13750 | 294.2927 | 114.9282 | 368.9511 | 309.8030 | 298.5109 | 309.9021 | -0.2469 | 0.0694 |
| Tb927.8.480 | 281.1714 | 332.6156 | 14.0108 | 326.0271 | 277.7414 | 223.5112 | -0.3901 | 0.0694 |
| Tb927.10.2520 | 5.6234 | 208.2228 | 140.1080 | 73.0084 | 116.4722 | 74.8386 | 0.4210 | 0.0694 |
| Tb927.11.11900 | 1394.6100 | 731.4840 | 770.5941 | 1056.4978 | 1256.7594 | 1031.6675 | -0.2066 | 0.0693 |
| Tb927.7.2650 | 7.4979 | 2.7042 | 18.6811 | 2.7040 | 13.8463 | 2.7625 | 0.4705 | 0.0691 |
| Tb927.6.2420 | 262.4266 | 1.3521 | 621.1455 | 265.3799 | 144.9794 | 206.4339 | 0.5169 | 0.0680 |
| Tb927.11.11470 | 44.9874 | 121.6887 | 9.3405 | 64.8964 | 82.2636 | 81.8704 | -0.3475 | 0.0680 |
| Tb927.5.3960 | 504.2340 | 974.8613 | 1176.9073 | 712.3152 | 878.8357 | 695.6473 | 0.2142 | 0.0678 |
| Tb927.8.6036 | 140.5857 | 1.3521 | 42.0324 | 84.2108 | 74.5259 | 94.4272 | -0.4585 | 0.0674 |
| Tb927.7.6855 | 14.9958 | 39.2108 | 107.4161 | 67.2141 | 37.0593 | 19.3375 | 0.3522 | 0.0674 |
| Tb927.10.2370 | 159.3304 | 300.1653 | 639.8266 | 434.9603 | 410.9106 | 462.5929 | -0.2586 | 0.0671 |
| Tb927.11.9810 | 453.6232 | 175.7725 | 219.5026 | 402.5121 | 317.6514 | 278.2589 | -0.2318 | 0.0664 |
| Tb927.9.4630 | 179.9497 | 402.9246 | 140.1080 | 207.8230 | 205.2517 | 204.6760 | 0.2359 | 0.0662 |
| Tb927.11.4350 | 91.8493 | 59.4922 | 23.3513 | 45.5820 | 59.4578 | 43.6977 | 0.2627 | 0.0662 |
| Tb927.9.10560 | 348.6525 | 649.0061 | 42.0324 | 295.1241 | 274.8907 | 253.3964 | 0.3421 | 0.0651 |
| Tb927.10.11585 | 11.2469 | 39.2108 | 9.3405 | 13.5201 | 17.9188 | 47.7159 | -0.3537 | 0.0651 |
| Tb927.4.3870 | 277.4224 | 177.1246 | 406.3132 | 305.1676 | 207.2879 | 226.7760 | 0.2116 | 0.0650 |
| Tb927.2.1860 | 1066.5768 | 1253.3931 | 1961.5122 | 1579.5318 | 1626.5383 | 1645.6955 | -0.1822 | 0.0643 |
| Tb927.10.5280 | 116.2175 | 185.2372 | 88.7351 | 159.9233 | 130.3185 | 163.9919 | -0.2047 | 0.0643 |
| Tb927.5.2680 | 134.9623 | 102.7593 | 14.0108 | 109.7058 | 94.0737 | 112.5090 | -0.3072 | 0.0643 |
| Tb927.9.2240 | 71.2301 | 1.3521 | 32.6919 | 33.9933 | 56.1999 | 49.7250 | -0.4148 | 0.0643 |
| Tb927.5.470 | 24.3682 | 6.7605 | 14.0108 | 13.5201 | 30.5434 | 12.3057 | -0.3253 | 0.0640 |
| Tb927.9.2855 | 232.4350 | 308.2779 | 219.5026 | 229.4551 | 232.5371 | 216.9817 | 0.1681 | 0.0640 |
| Tb927.11.10780 | 262.4266 | 41.9150 | 4.6703 | 117.8179 | 146.6084 | 150.9329 | -0.4171 | 0.0639 |
| Tb927.11.7150 | 125.5899 | 9.4647 | 116.7567 | 84.5971 | 127.0606 | 104.9749 | -0.3423 | 0.0638 |
| Tb927.1.4220 | 146.2091 | 152.7869 | 990.0966 | 392.4687 | 390.5484 | 242.5976 | 0.3235 | 0.0618 |
| Tb927.11.3550 | 209.9413 | 624.6684 | 154.1188 | 460.4554 | 324.9819 | 401.8179 | -0.2576 | 0.0615 |
| Tb927.6.570 | 202.4434 | 389.4037 | 4.6703 | 288.5572 | 316.0225 | 189.1056 | -0.4049 | 0.0615 |
| Tb927.11.14140 | 82.4769 | 16.2252 | 4.6703 | 61.8061 | 43.1680 | 30.8898 | -0.3637 | 0.0615 |
| Tb927.6.4440 | 153.7070 | 2.7042 | 116.7567 | 140.2226 | 139.6852 | 79.3590 | -0.4014 | 0.0613 |
| Tb927.6.3230 | 82.4769 | 64.9006 | 168.1296 | 105.4566 | 53.7564 | 104.4727 | 0.2362 | 0.0612 |
| Tb927.2.3305 | 5.6234 | 1.3521 | 9.3405 | 14.2927 | 3.2580 | 2.7625 | -0.4495 | 0.0607 |
| Tb927.7.2110 | 125.5899 | 132.5054 | 42.0324 | 164.5587 | 106.6983 | 88.1488 | -0.2394 | 0.0604 |
| Tb927.10.11830 | 1.8745 | 58.1401 | 4.6703 | 15.4515 | 24.0275 | 10.0454 | 0.4343 | 0.0600 |
| Tb927.3.3270 | 161.2049 | 219.0396 | 23.3513 | 131.7242 | 197.1068 | 169.5169 | -0.2891 | 0.0587 |
| Tb927.10.650 | 35.6150 | 94.6467 | 224.1728 | 186.5771 | 103.4403 | 133.1022 | -0.2749 | 0.0587 |
| Tb927.3.2740 | 86.2259 | 225.8001 | 158.7891 | 156.8329 | 174.7083 | 211.4567 | -0.2040 | 0.0585 |
| Tb927.10.7310 | 97.4727 | 54.0838 | 4.6703 | 67.2141 | 36.6521 | 21.3466 | 0.3455 | 0.0585 |
| Tb927.8.2020 | 16.8703 | 41.9150 | 70.0540 | 32.8345 | 34.6159 | 38.1727 | 0.2445 | 0.0583 |
| Tb927.7.2420 | 391.7654 | 2.7042 | 14.0108 | 97.7309 | 94.8882 | 104.2215 | 0.4648 | 0.0573 |
| Tb927.6.4540 | 365.5228 | 282.5881 | 490.3780 | 385.5155 | 448.3772 | 432.9588 | -0.1600 | 0.0557 |
| Tb927.7.2730 | 258.6777 | 152.7869 | 191.4810 | 210.5270 | 173.8938 | 152.1885 | 0.1684 | 0.0557 |
| Tb927.10.14950 | 716.0498 | 1254.7452 | 1279.6532 | 1049.9309 | 954.5833 | 898.0630 | 0.1624 | 0.0552 |
| Tb927.8.7070 | 179.9497 | 297.4611 | 387.6322 | 280.4451 | 223.1705 | 258.9214 | 0.1757 | 0.0552 |
| Tb927.7.1370 | 131.2133 | 492.1630 | 9.3405 | 166.1039 | 190.1836 | 139.6317 | 0.3588 | 0.0547 |
| Tb927.10.12750 | 571.7151 | 175.7725 | 789.2751 | 591.4070 | 632.4522 | 564.5542 | -0.2230 | 0.0541 |
| Tb927.11.6490 | 159.3304 | 91.9425 | 23.3513 | 108.1607 | 122.1736 | 100.4545 | -0.2482 | 0.0541 |
| Tb927.2.5210 | 183.6986 | 74.3653 | 140.1080 | 118.2041 | 115.6577 | 115.2715 | 0.1848 | 0.0534 |
| Tb927.1.2360 | 7.4979 | 27.0419 | 46.7027 | 36.3111 | 37.8738 | 20.0909 | -0.2678 | 0.0534 |
| Tb927.6.4040 | 157.4560 | 1.3521 | 340.9295 | 144.0854 | 118.5084 | 113.2624 | 0.4038 | 0.0533 |
| Tb927.4.2970 | 110.5941 | 33.8024 | 4.6703 | 74.1673 | 58.2361 | 55.7522 | -0.3103 | 0.0528 |
| Tb927.11.5640 | 601.7067 | 178.4767 | 116.7567 | 328.3448 | 335.9775 | 398.5531 | -0.2402 | 0.0525 |
| Tb927.9.8000 | 7.4979 | 55.4359 | 4.6703 | 28.9716 | 27.6927 | 31.3920 | -0.3186 | 0.0525 |

| | | | | | | | | |
|---|---|---|---|---|---|---|---|---|
| Tb927.1.2710 | 151.8325 | 139.2659 | 4.6703 | 64.8964 | 125.4316 | 184.8362 | -0.3290 | 0.0524 |
| Tb927.8.4180 | 104.9706 | 1.3521 | 4.6703 | 61.0335 | 53.7564 | 34.9079 | -0.4157 | 0.0524 |
| Tb927.2.1820 | 176.2007 | 24.3377 | 4.6703 | 69.1456 | 60.2723 | 32.6477 | 0.3548 | 0.0524 |
| Tb927.9.13580 | 209.9413 | 250.1378 | 56.0432 | 190.8263 | 190.1836 | 224.7669 | -0.2175 | 0.0522 |
| Tb927.8.2390 | 500.4850 | 114.9282 | 116.7567 | 269.6291 | 207.6952 | 141.8919 | 0.2461 | 0.0515 |
| Tb927.7.1430 | 217.4392 | 274.4755 | 140.1080 | 208.2093 | 256.9719 | 245.3601 | -0.1587 | 0.0505 |
| Tb927.11.14595 | 209.9413 | 1.3521 | 144.7783 | 124.3848 | 52.1274 | 96.9386 | 0.3773 | 0.0503 |
| Tb927.10.9610 | 65.6067 | 45.9713 | 149.4485 | 136.7460 | 93.2592 | 66.5511 | -0.2122 | 0.0498 |
| Tb927.4.1430 | 13.1213 | 74.3653 | 457.6862 | 172.6708 | 206.8807 | 301.6146 | -0.3329 | 0.0497 |
| Tb927.7.4730 | 157.4560 | 351.5450 | 42.0324 | 185.8046 | 259.0081 | 213.9680 | -0.2460 | 0.0496 |
| Tb927.11.11690 | 421.7571 | 123.0407 | 457.6862 | 348.4318 | 352.6746 | 448.0270 | -0.2021 | 0.0495 |
| Tb927.11.1390 | 219.3137 | 40.5629 | 574.4429 | 241.8163 | 214.2111 | 230.2919 | 0.2734 | 0.0494 |
| Tb927.9.920 | 3.7490 | 1.3521 | 4.6703 | 2.3177 | 9.3666 | 0.7534 | -0.4386 | 0.0490 |
| Tb927.11.14220 | 11.2469 | 97.3509 | 4.6703 | 38.2425 | 68.0100 | 39.1772 | -0.3223 | 0.0487 |
| Tb927.2.1250 | 74.9790 | 139.2659 | 102.7459 | 92.7091 | 115.6577 | 146.6635 | -0.1599 | 0.0466 |
| Tb927.10.13130 | 50.6108 | 1.3521 | 46.7027 | 15.0652 | 23.6202 | 38.9261 | 0.3229 | 0.0466 |
| Tb927.11.10870 | 196.8200 | 40.5629 | 4.6703 | 51.7626 | 70.0462 | 75.0897 | 0.3111 | 0.0465 |
| Tb927.9.2853 | 196.8200 | 270.4192 | 289.5566 | 250.3147 | 210.1386 | 228.2828 | 0.1323 | 0.0462 |
| Tb927.8.7920 | 97.4727 | 77.0695 | 116.7567 | 104.2978 | 103.4403 | 109.7465 | -0.1393 | 0.0462 |
| Tb927.7.4220 | 142.4602 | 166.3078 | 74.7243 | 149.4935 | 94.4809 | 101.4590 | 0.1667 | 0.0462 |
| Tb927.8.1530 | 48.7364 | 68.9569 | 9.3405 | 5.4080 | 54.5709 | 45.2045 | 0.2995 | 0.0462 |
| Tb927.10.10540 | 7.4979 | 1.3521 | 4.6703 | 3.8629 | 3.2580 | 3.2648 | 0.3387 | 0.0462 |
| Tb927.6.2430 | 13.1213 | 20.2814 | 247.5242 | 99.2760 | 132.7620 | 109.7465 | -0.3079 | 0.0455 |
| Tb927.6.1170 | 101.2217 | 36.5066 | 56.0432 | 37.8562 | 102.6259 | 82.8749 | -0.2033 | 0.0455 |
| Tb927.3.1100 | 9.3724 | 66.2527 | 163.4593 | 93.4817 | 58.6433 | 42.6932 | 0.2739 | 0.0453 |
| Tb927.9.4050 | 46.8619 | 21.6335 | 23.3513 | 23.1773 | 74.9332 | 12.3057 | -0.2539 | 0.0453 |
| Tb927.11.10020 | 453.6232 | 371.8264 | 396.9727 | 539.6444 | 366.5209 | 429.4429 | -0.1276 | 0.0451 |
| Tb927.11.10700 | 224.9371 | 95.9988 | 32.6919 | 176.1473 | 129.0968 | 110.7511 | -0.2205 | 0.0450 |
| Tb927.7.4645 | 56.2343 | 128.4491 | 42.0324 | 88.4600 | 69.6390 | 43.1954 | 0.1948 | 0.0449 |
| Tb927.3.2610 | 95.5983 | 247.4336 | 4.6703 | 139.4500 | 146.2011 | 144.4033 | -0.2931 | 0.0447 |
| Tb927.7.4050 | 536.1001 | 355.6013 | 135.4377 | 324.4820 | 296.8819 | 289.0578 | 0.1803 | 0.0446 |
| Tb927.11.10880 | 491.1127 | 63.5485 | 158.7891 | 285.4669 | 289.5515 | 259.1725 | -0.2237 | 0.0442 |
| Tb927.10.6020 | 11.2469 | 6.7605 | 23.3513 | 20.0870 | 11.8101 | 12.8079 | -0.2252 | 0.0442 |
| Tb927.10.3520 | 108.7196 | 66.2527 | 4.6703 | 89.6188 | 64.7520 | 63.5375 | -0.2530 | 0.0434 |
| Tb927.8.5650 | 251.1798 | 265.0108 | 205.4918 | 181.9417 | 318.0587 | 294.8339 | -0.1354 | 0.0430 |
| Tb927.8.2930 | 28.1171 | 1.3521 | 98.0756 | 30.1305 | 25.6565 | 44.2000 | 0.3106 | 0.0430 |
| Tb927.10.9620 | 1.8745 | 51.3797 | 4.6703 | 29.3579 | 7.3304 | 10.7989 | 0.3361 | 0.0430 |
| Tb927.1.1790 | 521.1043 | 121.6887 | 625.8158 | 348.8181 | 434.9381 | 322.7100 | 0.1932 | 0.0427 |
| Tb927.8.610 | 513.6064 | 45.9713 | 326.9187 | 300.1458 | 428.0150 | 310.6555 | -0.2305 | 0.0427 |
| Tb927.1.780 | 80.6025 | 205.5186 | 14.0108 | 134.8145 | 117.6939 | 106.2306 | -0.2380 | 0.0427 |
| Tb927.10.10560 | 1.8745 | 1.3521 | 4.6703 | 1.9314 | 3.2580 | 3.5159 | -0.3594 | 0.0427 |
| Tb927.7.350 | 211.8158 | 58.1401 | 9.3405 | 61.0335 | 54.5709 | 118.5363 | 0.2667 | 0.0424 |
| Tb927.9.7000 | 281.1714 | 348.8408 | 28.0216 | 297.0555 | 153.1243 | 108.2397 | 0.2448 | 0.0424 |
| Tb927.7.1700 | 243.6819 | 39.2108 | 4.6703 | 104.2978 | 151.0881 | 99.7011 | -0.2938 | 0.0422 |
| Tb927.9.2260 | 264.3011 | 208.2228 | 130.7675 | 244.5203 | 232.5371 | 190.6124 | -0.1367 | 0.0420 |
| Tb927.11.12210 | 256.8032 | 156.8431 | 14.0108 | 118.2041 | 243.9400 | 148.1704 | -0.2441 | 0.0413 |
| Tb927.8.7820 | 1893.2206 | 1312.8853 | 2591.9983 | 1515.4080 | 1895.7275 | 1886.5351 | 0.1290 | 0.0406 |
| Tb927.9.10710 | 176.2007 | 1.3521 | 9.3405 | 66.0553 | 101.4041 | 70.0670 | -0.3369 | 0.0404 |
| Tb927.10.1750 | 14.9958 | 63.5485 | 74.7243 | 41.3328 | 65.1593 | 66.3000 | -0.1931 | 0.0404 |
| Tb927.10.2080 | 82.4769 | 52.7317 | 4.6703 | 47.8997 | 42.3535 | 31.8943 | 0.2296 | 0.0404 |
| Tb927.10.4010 | 91.8493 | 27.0419 | 4.6703 | 25.1087 | 83.8926 | 40.9352 | -0.2521 | 0.0388 |
| Tb927.10.8720 | 127.4644 | 182.5330 | 4.6703 | 122.4533 | 118.1012 | 136.6181 | -0.2463 | 0.0385 |
| Tb927.1.1760 | 136.8367 | 1.3521 | 9.3405 | 9.2709 | 51.3129 | 57.0079 | 0.3366 | 0.0385 |
| Tb927.5.910 | 71.2301 | 55.4359 | 4.6703 | 30.9030 | 54.1636 | 30.3875 | 0.2227 | 0.0385 |
| Tb927.10.4770 | 61.8577 | 366.4180 | 191.4810 | 232.5454 | 187.3329 | 285.2907 | -0.1836 | 0.0382 |
| Tb927.10.12660 | 582.9620 | 669.2876 | 835.9778 | 737.8102 | 606.3885 | 589.6678 | 0.1086 | 0.0381 |
| Tb927.11.16575 | 89.9748 | 1.3521 | 4.6703 | 62.9650 | 36.2448 | 21.8488 | -0.3169 | 0.0379 |
| Tb927.8.6040 | 123.7154 | 22.9856 | 42.0324 | 41.7191 | 82.6708 | 40.9352 | 0.1985 | 0.0378 |
| Tb927.8.7900 | 93.7238 | 73.0132 | 130.7675 | 100.0486 | 113.2142 | 106.2306 | -0.1232 | 0.0378 |
| Tb927.11.12640 | 191.1965 | 329.9115 | 392.3024 | 266.1525 | 338.0137 | 228.5339 | 0.1291 | 0.0377 |
| Tb927.7.1660 | 254.9287 | 201.4623 | 4.6703 | 188.1223 | 172.2648 | 192.1192 | -0.2521 | 0.0377 |
| Tb927.2.4240 | 163.0794 | 100.0551 | 23.3513 | 98.1172 | 58.2361 | 98.1943 | 0.1887 | 0.0377 |
| Tb927.3.2250 | 560.4683 | 340.7282 | 546.4213 | 434.5741 | 430.0512 | 474.6474 | 0.1096 | 0.0363 |
| Tb927.11.10810 | 121.8409 | 174.4204 | 79.3945 | 157.2192 | 163.3054 | 96.4363 | -0.1352 | 0.0363 |
| Tb927.10.12840 | 1.8745 | 17.5772 | 4.6703 | 0.3863 | 7.7377 | 11.8034 | 0.3249 | 0.0363 |
| Tb927.9.12430 | 65.6067 | 1.3521 | 4.6703 | 43.6505 | 38.2811 | 7.7852 | -0.3031 | 0.0359 |
| Tb927.6.1220 | 82.4769 | 1.3521 | 4.6703 | 10.0435 | 38.6883 | 24.1091 | 0.2990 | 0.0350 |
| Tb927.4.5310 | 31.8661 | 156.8431 | 70.0540 | 122.4533 | 45.2042 | 62.0306 | 0.1812 | 0.0350 |
| Tb927.9.7770 | 37.4895 | 620.6121 | 224.1728 | 351.1358 | 345.7514 | 322.7100 | -0.2060 | 0.0344 |
| Tb927.6.170 | 14.9958 | 33.8024 | 56.0432 | 18.1555 | 42.3535 | 30.1363 | 0.1679 | 0.0343 |
| Tb927.4.3760 | 253.0542 | 436.7270 | 116.7567 | 329.1174 | 281.8138 | 284.5373 | -0.1418 | 0.0342 |
| Tb927.11.16910 | 18.7448 | 112.2240 | 308.2376 | 170.7393 | 149.4591 | 180.8181 | -0.2039 | 0.0341 |
| Tb927.8.7280 | 288.6693 | 167.6599 | 116.7567 | 260.3581 | 188.9619 | 179.8135 | -0.1263 | 0.0336 |
| Tb927.2.6070 | 320.5354 | 246.0815 | 65.3837 | 135.9734 | 237.0168 | 198.8999 | 0.1538 | 0.0330 |
| Tb927.7.4290 | 168.7028 | 390.7558 | 112.0864 | 271.9468 | 211.3604 | 260.1771 | -0.1370 | 0.0325 |
| Tb927.6.2950 | 91.8493 | 100.0551 | 9.3405 | 86.9148 | 57.8289 | 87.3954 | -0.1786 | 0.0325 |
| Tb927.11.9040 | 1.8745 | 1.3521 | 32.6919 | 8.1120 | 6.5159 | 24.6113 | -0.2747 | 0.0325 |

| | | | | | | | | |
|---|---|---|---|---|---|---|---|---|
| Tb927.9.5860 | 9.3724 | 2.7042 | 4.6703 | 12.3612 | 0.8145 | 0.2511 | 0.3286 | 0.0325 |
| Tb927.3.5060 | 659.8155 | 754.4696 | 42.0324 | 657.0760 | 463.0381 | 549.9883 | -0.1940 | 0.0323 |
| Tb927.6.1570 | 43.1129 | 247.4336 | 630.4861 | 254.9501 | 485.8438 | 304.8793 | -0.1894 | 0.0323 |
| Tb927.10.14440 | 273.6735 | 59.4922 | 121.4269 | 181.5554 | 159.2330 | 162.4851 | -0.1452 | 0.0323 |
| Tb927.2.940 | 7.4979 | 133.8575 | 144.7783 | 96.5720 | 75.7477 | 75.8431 | 0.1981 | 0.0323 |
| Tb927.10.1060 | 7.4979 | 98.7030 | 88.7351 | 77.2576 | 26.8782 | 65.0443 | 0.1977 | 0.0323 |
| Tb927.9.13150 | 84.3514 | 1.3521 | 9.3405 | 31.2893 | 16.2898 | 32.8988 | 0.2546 | 0.0323 |
| Tb927.8.8110 | 5.6234 | 41.9150 | 18.6811 | 28.5853 | 21.5840 | 26.1182 | -0.1769 | 0.0323 |
| Tb927.10.14980 | 157.4560 | 394.8121 | 481.0375 | 339.1609 | 287.9225 | 318.9430 | 0.1229 | 0.0323 |
| Tb927.1.2780 | 58.1088 | 1.3521 | 4.6703 | 39.0151 | 25.6565 | 13.0591 | -0.2525 | 0.0322 |
| Tb927.10.13970 | 61.8577 | 301.5174 | 289.5566 | 266.5388 | 195.0706 | 259.1725 | -0.1460 | 0.0319 |
| Tb927.10.9445 | 59.9832 | 118.9845 | 98.0756 | 130.9516 | 83.0781 | 85.8886 | -0.1143 | 0.0318 |
| Tb927.7.2600 | 31.8661 | 1.3521 | 23.3513 | 16.2241 | 24.8420 | 22.8534 | -0.2065 | 0.0318 |
| Tb927.3.4970 | 234.3095 | 93.2946 | 126.0972 | 162.2410 | 153.9388 | 176.0465 | -0.1152 | 0.0318 |
| Tb927.7.7070 | 35.6150 | 173.0683 | 242.8539 | 171.5119 | 141.7214 | 185.0874 | -0.1520 | 0.0315 |
| Tb927.3.790 | 5.6234 | 55.4359 | 247.5242 | 153.3564 | 134.7982 | 66.0488 | -0.2166 | 0.0314 |
| Tb927.7.6360 | 78.7280 | 33.8024 | 9.3405 | 55.6255 | 26.8782 | 57.5102 | -0.1676 | 0.0314 |
| Tb927.11.10280 | 4455.6291 | 3612.8008 | 4352.6890 | 4067.6131 | 3737.6986 | 3952.6325 | 0.0790 | 0.0313 |
| Tb927.8.4760 | 367.3973 | 73.0132 | 46.7027 | 163.3998 | 197.1068 | 189.1056 | -0.1668 | 0.0310 |
| Tb927.9.2490 | 123.7154 | 1.3521 | 14.0108 | 33.2208 | 65.9738 | 65.7977 | -0.2364 | 0.0305 |
| Tb927.1.5030 | 189.3221 | 82.4779 | 439.0051 | 163.7861 | 273.2617 | 203.1692 | 0.1397 | 0.0303 |
| Tb927.10.3150 | 213.6902 | 6.7605 | 158.7891 | 170.7393 | 152.3098 | 108.7420 | -0.1920 | 0.0300 |
| Tb927.3.5020 | 22.4937 | 118.9845 | 186.8107 | 161.4684 | 128.6896 | 72.3272 | -0.1558 | 0.0295 |
| Tb927.10.5070 | 31.8661 | 1.3521 | 65.3837 | 29.7442 | 34.6159 | 18.8352 | 0.2017 | 0.0292 |
| Tb927.7.7220 | 71.2301 | 106.8156 | 168.1296 | 142.5403 | 91.2230 | 83.6284 | 0.1091 | 0.0289 |
| Tb927.1.2260 | 1.8745 | 1.3521 | 14.0108 | 0.7726 | 4.0725 | 13.0591 | -0.2608 | 0.0286 |
| Tb927.9.11330 | 3.7490 | 169.0120 | 56.0432 | 44.4231 | 46.0187 | 109.7465 | 0.1999 | 0.0284 |
| Tb927.10.15100 | 67.4811 | 25.6898 | 18.6811 | 44.4231 | 42.3535 | 37.9216 | -0.1272 | 0.0284 |
| Tb927.11.6790 | 832.2673 | 569.2325 | 345.5998 | 682.5710 | 590.5059 | 599.7132 | -0.0967 | 0.0284 |
| Tb927.6.3720 | 243.6819 | 219.0396 | 4.6703 | 180.3965 | 143.3504 | 212.2101 | -0.1887 | 0.0284 |
| Tb927.8.7890 | 93.7238 | 73.0132 | 144.7783 | 100.8212 | 116.4722 | 109.9977 | -0.0935 | 0.0280 |
| Tb927.5.3810 | 61.8577 | 136.5617 | 9.3405 | 55.6255 | 63.9375 | 116.7783 | -0.1609 | 0.0279 |
| Tb927.4.920 | 43.1129 | 62.1964 | 163.4593 | 82.2794 | 82.6708 | 77.0988 | 0.1200 | 0.0279 |
| Tb927.10.12450 | 69.3556 | 10.8168 | 214.8323 | 93.0954 | 66.3810 | 98.6965 | 0.1702 | 0.0278 |
| Tb927.4.770 | 744.1669 | 980.2697 | 2685.4036 | 1519.2709 | 1208.2972 | 1343.8298 | 0.1131 | 0.0275 |
| Tb927.6.3020 | 369.2717 | 227.1521 | 621.1455 | 434.9603 | 375.4803 | 320.9521 | 0.0993 | 0.0275 |
| Tb927.11.13150 | 86.2259 | 63.5485 | 261.5350 | 132.1105 | 144.9794 | 163.4897 | -0.1213 | 0.0275 |
| Tb927.8.7930 | 103.0962 | 74.3653 | 135.4377 | 95.0269 | 119.3229 | 114.2670 | -0.0889 | 0.0275 |
| Tb927.8.2470 | 86.2259 | 113.5761 | 28.0216 | 97.7309 | 73.3042 | 80.6147 | -0.1143 | 0.0275 |
| Tb927.9.5370 | 74.9790 | 43.2671 | 28.0216 | 13.9064 | 78.5984 | 71.0715 | -0.1460 | 0.0275 |
| Tb927.10.5620 | 41.2385 | 59.4922 | 18.6811 | 53.6940 | 33.3941 | 25.8670 | 0.1225 | 0.0275 |
| Tb927.11.5380 | 103.0962 | 117.6324 | 9.3405 | 76.0987 | 59.8651 | 75.5920 | 0.1451 | 0.0274 |
| Tb927.10.4980 | 260.5521 | 899.1439 | 1027.4588 | 818.9307 | 619.0131 | 585.3985 | 0.1107 | 0.0268 |
| Tb927.1.1550 | 80.6025 | 133.8575 | 163.4593 | 100.4349 | 109.1418 | 142.6454 | 0.0902 | 0.0268 |
| Tb927.5.890 | 63.7322 | 45.9713 | 14.0108 | 30.1305 | 51.3129 | 35.6613 | 0.1203 | 0.0268 |
| Tb927.6.630 | 108.7196 | 47.3234 | 149.4485 | 87.3011 | 101.4041 | 91.9158 | 0.1014 | 0.0263 |
| Tb927.7.690 | 1.8745 | 44.6192 | 4.6703 | 12.3612 | 28.5072 | 19.8398 | -0.1870 | 0.0257 |
| Tb927.7.2985 | 61.8577 | 21.6335 | 4.6703 | 49.0586 | 27.6927 | 23.6068 | -0.1452 | 0.0250 |
| Tb927.10.1900 | 1.8745 | 344.7845 | 831.3075 | 363.1108 | 275.2979 | 383.4850 | 0.2024 | 0.0248 |
| Tb927.4.3120 | 63.7322 | 327.2073 | 228.8431 | 247.2244 | 196.6995 | 224.7669 | -0.1095 | 0.0243 |
| Tb927.1.4690 | 119.9665 | 205.5186 | 51.3729 | 148.3346 | 93.6665 | 168.2612 | -0.1057 | 0.0243 |
| Tb927.8.2410 | 43.1129 | 2.7042 | 126.0972 | 24.7224 | 61.9013 | 63.2863 | 0.1681 | 0.0239 |
| Tb927.9.12000 | 9.3724 | 31.0982 | 93.4053 | 50.9900 | 46.8332 | 43.6977 | -0.1306 | 0.0239 |
| Tb927.11.2460 | 73.1046 | 31.0982 | 4.6703 | 13.5201 | 51.3129 | 35.6613 | 0.1480 | 0.0238 |
| Tb927.9.1340 | 131.2133 | 2.7042 | 14.0108 | 64.5101 | 47.6477 | 56.0034 | -0.1737 | 0.0232 |
| Tb927.11.12590 | 320.5354 | 144.6743 | 14.0108 | 193.9166 | 175.5228 | 161.9828 | -0.1400 | 0.0232 |
| Tb927.1.2400 | 16.8703 | 32.4503 | 56.0432 | 30.9030 | 43.1680 | 20.8443 | 0.1068 | 0.0232 |
| Tb927.8.6860 | 174.3263 | 33.8024 | 172.7999 | 69.1456 | 192.6271 | 148.9238 | -0.1176 | 0.0229 |
| Tb927.7.3550 | 223.0626 | 567.8804 | 242.8539 | 329.1174 | 376.7020 | 394.5350 | -0.0850 | 0.0229 |
| Tb927.9.13520 | 204.3179 | 255.5462 | 23.3513 | 195.0755 | 144.1649 | 191.3658 | -0.1229 | 0.0229 |
| Tb927.6.3600 | 149.9581 | 260.9546 | 191.4810 | 173.8296 | 214.2111 | 186.5942 | 0.0712 | 0.0229 |
| Tb927.9.12490 | 118.0920 | 78.4216 | 154.1188 | 78.4165 | 129.0968 | 160.4760 | -0.0839 | 0.0229 |
| Tb927.9.6390 | 164.9539 | 94.6467 | 9.3405 | 75.3262 | 80.6346 | 92.6693 | 0.1309 | 0.0229 |
| Tb927.9.1500 | 3.7490 | 143.3222 | 14.0108 | 67.9867 | 52.1274 | 63.2863 | -0.1658 | 0.0229 |
| Tb927.8.3390 | 97.4727 | 16.2252 | 9.3405 | 44.8094 | 43.5753 | 48.9716 | -0.1342 | 0.0229 |
| Tb927.11.3270 | 29.9916 | 50.0276 | 9.3405 | 9.2709 | 30.1362 | 44.7022 | 0.1296 | 0.0229 |
| Tb927.11.6310 | 26.2427 | 14.8731 | 284.8863 | 111.6372 | 101.4041 | 143.6499 | -0.1518 | 0.0229 |
| Tb927.3.720 | 73.1046 | 1.3521 | 9.3405 | 40.9465 | 28.9144 | 25.3648 | -0.1676 | 0.0228 |
| Tb927.8.3520 | 69.3556 | 124.3928 | 102.7459 | 104.2978 | 100.5896 | 106.7329 | -0.0711 | 0.0224 |
| Tb927.10.3200 | 1.8745 | 13.5210 | 140.1080 | 13.1338 | 51.3129 | 69.8159 | 0.1787 | 0.0224 |
| Tb927.9.12850 | 127.4644 | 185.2372 | 448.3456 | 264.2210 | 234.1661 | 304.3771 | -0.0884 | 0.0216 |
| Tb927.10.5800 | 74.9790 | 1.3521 | 4.6703 | 25.8813 | 23.2130 | 24.1091 | 0.1668 | 0.0212 |
| Tb927.6.1710 | 209.9413 | 409.6851 | 9.3405 | 197.3932 | 242.3110 | 254.9032 | -0.1357 | 0.0208 |
| Tb927.9.9080 | 215.5647 | 27.0419 | 135.4377 | 68.7593 | 131.5403 | 149.6772 | 0.1073 | 0.0200 |
| Tb927.5.3320 | 11.2469 | 36.5066 | 135.4377 | 68.7593 | 43.9825 | 51.9852 | 0.1155 | 0.0197 |
| Tb927.11.4710 | 91.8493 | 198.7581 | 396.9727 | 224.0471 | 207.2879 | 212.7124 | 0.0835 | 0.0197 |
| Tb927.8.5380 | 125.5899 | 178.4767 | 4.6703 | 94.6406 | 90.0012 | 101.4590 | 0.1253 | 0.0197 |

| | | | | | | | | |
|---|---|---|---|---|---|---|---|---|
| Tb927.10.5430 | 119.9665 | 1.3521 | 149.4485 | 67.6004 | 86.7433 | 88.6511 | 0.1457 | 0.0197 |
| Tb927.9.2891 | 28.1171 | 36.5066 | 51.3729 | 22.0184 | 53.3492 | 45.2045 | -0.0826 | 0.0197 |
| Tb927.11.17016 | 5.6234 | 31.0982 | 79.3945 | 41.7191 | 15.8826 | 45.9579 | 0.1208 | 0.0196 |
| Tb927.10.12740 | 3.7490 | 1.3521 | 177.4702 | 40.5602 | 51.7202 | 66.8022 | 0.1717 | 0.0195 |
| Tb927.11.16480 | 3.7490 | 132.5054 | 4.6703 | 60.6472 | 42.7608 | 55.7522 | -0.1507 | 0.0194 |
| Tb927.2.2910 | 134.9623 | 82.4779 | 476.3672 | 270.4016 | 185.2967 | 188.3521 | 0.0949 | 0.0192 |
| Tb927.9.14200 | 140.5857 | 235.2647 | 4.6703 | 203.1875 | 103.8476 | 111.2533 | -0.1248 | 0.0186 |
| Tb927.8.6520 | 56.2343 | 52.7317 | 121.4269 | 28.9716 | 90.4085 | 94.1761 | 0.0862 | 0.0186 |
| Tb927.6.2000 | 48.7364 | 2.7042 | 135.4377 | 76.8713 | 57.0144 | 66.3000 | -0.1272 | 0.0185 |
| Tb927.8.4810 | 189.3221 | 266.3629 | 929.3832 | 533.8501 | 455.7076 | 474.1451 | -0.0861 | 0.0184 |
| Tb927.11.14640 | 78.7280 | 75.7174 | 4.6703 | 59.8746 | 27.6927 | 63.0352 | 0.1083 | 0.0183 |
| Tb927.2.4950 | 586.7109 | 362.3618 | 144.7783 | 297.0555 | 449.5990 | 410.3565 | -0.0755 | 0.0178 |
| Tb927.8.2920 | 37.4895 | 1.3521 | 60.7135 | 25.8813 | 21.9913 | 41.1863 | 0.1216 | 0.0175 |
| Tb927.10.5380 | 33.7406 | 28.3940 | 4.6703 | 31.6756 | 12.2174 | 21.5977 | 0.0910 | 0.0158 |
| Tb927.11.8270 | 279.2969 | 263.6587 | 168.1296 | 269.6291 | 275.7052 | 196.1374 | -0.0525 | 0.0157 |
| Tb927.8.600 | 7.4979 | 79.7737 | 9.3405 | 40.1740 | 40.3173 | 11.3011 | 0.1121 | 0.0155 |
| Tb927.10.15110 | 59.9832 | 37.8587 | 18.6811 | 48.2860 | 39.9101 | 37.1682 | -0.0665 | 0.0151 |
| Tb927.9.7550 | 286.7948 | 283.9402 | 116.7567 | 281.9903 | 223.9850 | 214.9726 | -0.0582 | 0.0151 |
| Tb927.10.5540 | 1.8745 | 1.3521 | 4.6703 | 1.5452 | 0.8145 | 5.2739 | -0.1514 | 0.0151 |
| Tb927.11.5240 | 307.4140 | 147.3785 | 275.5458 | 222.5019 | 259.4153 | 271.7294 | -0.0499 | 0.0146 |
| Tb927.7.6340 | 524.8532 | 114.9282 | 121.4269 | 295.8966 | 277.3341 | 230.2919 | -0.0738 | 0.0146 |
| Tb927.9.9610 | 1.8745 | 63.5485 | 84.0648 | 67.6004 | 51.7202 | 39.1772 | -0.1006 | 0.0146 |
| Tb927.5.1150 | 18.7448 | 112.2240 | 37.3621 | 41.3328 | 83.4853 | 36.4147 | 0.0815 | 0.0146 |
| Tb927.10.11200 | 91.8493 | 1.3521 | 4.6703 | 18.9281 | 41.5390 | 30.3875 | 0.1245 | 0.0146 |
| Tb927.7.5200 | 82.4769 | 232.5605 | 401.6430 | 171.1256 | 255.7501 | 254.4010 | 0.0645 | 0.0138 |
| Tb927.11.5150 | 781.6564 | 918.0733 | 1270.3127 | 944.4743 | 1077.9787 | 1029.1561 | -0.0412 | 0.0137 |
| Tb927.3.5100 | 185.5731 | 135.2096 | 177.4702 | 65.2827 | 245.9762 | 166.0010 | 0.0601 | 0.0137 |
| Tb927.11.7400 | 163.0794 | 632.7810 | 224.1728 | 460.0691 | 256.1574 | 352.8463 | -0.0634 | 0.0136 |
| Tb927.11.15150 | 59.9832 | 504.3319 | 70.0540 | 319.0739 | 184.4822 | 171.5260 | -0.0822 | 0.0134 |
| Tb927.5.760 | 9.3724 | 39.2108 | 46.7027 | 19.3144 | 17.1043 | 62.5329 | -0.0798 | 0.0134 |
| Tb927.10.9870 | 228.6861 | 113.5761 | 18.6811 | 88.4600 | 123.8026 | 133.8556 | 0.0738 | 0.0128 |
| Tb927.11.13290 | 39.3640 | 77.0695 | 14.0108 | 39.7877 | 48.4622 | 40.6841 | 0.0628 | 0.0127 |
| Tb927.10.9910 | 241.8074 | 419.1498 | 4.6703 | 244.9066 | 225.2067 | 242.3464 | -0.0918 | 0.0124 |
| Tb927.2.2190 | 5.6234 | 41.9150 | 84.0648 | 25.4950 | 54.5709 | 41.6886 | 0.0776 | 0.0124 |
| Tb927.2.2670 | 1.8745 | 178.4767 | 4.6703 | 78.0302 | 54.1636 | 41.1863 | 0.1105 | 0.0124 |
| Tb927.5.4200 | 3.7490 | 6.7605 | 4.6703 | 5.7943 | 4.8869 | 4.0182 | 0.0827 | 0.0124 |
| Tb927.7.1550 | 9.3724 | 262.3066 | 172.7999 | 161.0821 | 137.6490 | 170.5215 | -0.0785 | 0.0119 |
| Tb927.7.730 | 151.8325 | 78.4216 | 116.7567 | 155.2878 | 100.9969 | 100.7056 | -0.0436 | 0.0118 |
| Tb927.1.3130 | 88.1004 | 178.4767 | 14.0108 | 93.8680 | 116.0650 | 88.1488 | -0.0661 | 0.0117 |
| Tb927.10.7740 | 281.1714 | 174.4204 | 56.0432 | 171.8982 | 174.7083 | 186.8453 | -0.0485 | 0.0097 |
| Tb927.10.10120 | 41.2385 | 87.8862 | 4.6703 | 32.8345 | 72.0824 | 26.1182 | 0.0664 | 0.0093 |
| Tb927.8.4700 | 1.8745 | 14.8731 | 4.6703 | 6.5669 | 7.7377 | 7.2829 | 0.0712 | 0.0093 |
| Tb927.8.2820 | 108.7196 | 48.6755 | 14.0108 | 85.3697 | 42.7608 | 39.6795 | 0.0558 | 0.0092 |
| Tb927.8.860 | 14.9958 | 362.3618 | 485.7078 | 299.7595 | 373.0368 | 229.0362 | -0.0665 | 0.0089 |
| Tb927.9.8815 | 58.1088 | 174.4204 | 4.6703 | 55.6255 | 104.2548 | 91.9158 | -0.0660 | 0.0089 |
| Tb927.7.5615 | 5.6234 | 79.7737 | 4.6703 | 12.3612 | 40.3173 | 44.7022 | -0.0737 | 0.0089 |
| Tb927.5.4260 | 1.8745 | 4.0563 | 14.0108 | 5.7943 | 6.5159 | 5.7761 | -0.0682 | 0.0089 |
| Tb927.8.3610 | 95.5983 | 170.3641 | 275.5458 | 213.2310 | 180.8170 | 156.7090 | -0.0365 | 0.0086 |
| Tb927.10.14900 | 91.8493 | 1.3521 | 14.0108 | 19.3144 | 31.7651 | 51.7341 | 0.0708 | 0.0079 |
| Tb927.10.11670 | 35.6150 | 152.7869 | 252.1944 | 125.1573 | 158.4185 | 140.6363 | 0.0427 | 0.0075 |
| Tb927.7.2630 | 785.4054 | 242.0252 | 410.9835 | 582.1361 | 482.1786 | 408.5986 | -0.0337 | 0.0073 |
| Tb927.3.3410 | 71.2301 | 106.8156 | 168.1296 | 79.1890 | 125.8388 | 144.9056 | -0.0323 | 0.0073 |
| Tb927.5.3590 | 56.2343 | 52.7317 | 93.4053 | 66.0553 | 49.6839 | 78.6056 | 0.0299 | 0.0073 |
| Tb927.10.10610 | 73.1046 | 105.4635 | 116.7567 | 158.7644 | 75.3404 | 66.8022 | -0.0329 | 0.0073 |
| Tb927.3.5440 | 89.9748 | 85.1821 | 9.3405 | 77.6439 | 50.4984 | 54.4966 | 0.0445 | 0.0073 |
| Tb927.11.10630 | 134.9623 | 31.0982 | 4.6703 | 62.5787 | 48.8695 | 68.0579 | -0.0524 | 0.0071 |
| Tb927.10.1980 | 163.0794 | 159.5473 | 4.6703 | 86.1422 | 138.8707 | 94.1761 | 0.0499 | 0.0067 |
| Tb927.11.9560 | 946.6103 | 405.6288 | 28.0216 | 438.8232 | 474.8482 | 515.3315 | -0.0472 | 0.0061 |
| Tb927.10.4100 | 3.7490 | 4.0563 | 93.4053 | 41.3328 | 34.6159 | 17.5795 | 0.0557 | 0.0060 |
| Tb927.3.2310 | 136.8367 | 68.9569 | 32.6919 | 72.2359 | 80.6346 | 84.1306 | 0.0300 | 0.0058 |
| Tb927.10.12520 | 318.6609 | 18.9293 | 88.7351 | 107.0018 | 185.2967 | 122.5545 | 0.0418 | 0.0057 |
| Tb927.3.2650 | 151.8325 | 94.6467 | 284.8863 | 165.7176 | 147.8301 | 222.0044 | -0.0267 | 0.0056 |
| Tb927.8.3970 | 52.4853 | 120.3366 | 350.2700 | 212.8447 | 130.7258 | 162.7363 | 0.0325 | 0.0051 |
| Tb927.9.5630 | 1.8745 | 54.0838 | 4.6703 | 22.4047 | 20.7695 | 21.8488 | -0.0475 | 0.0051 |
| Tb927.11.440 | 204.3179 | 198.7581 | 789.2751 | 533.4638 | 360.4122 | 315.1759 | -0.0274 | 0.0045 |
| Tb927.8.7330 | 1.8745 | 44.6192 | 88.7351 | 31.6756 | 46.4260 | 58.2636 | -0.0402 | 0.0045 |
| Tb927.8.7840 | 144.3346 | 60.8443 | 9.3405 | 77.2576 | 77.7839 | 57.7613 | 0.0325 | 0.0045 |
| Tb927.11.1580 | 9.3724 | 1.3521 | 14.0108 | 1.1589 | 19.5478 | 2.0091 | 0.0509 | 0.0045 |
| Tb927.10.6630 | 138.7112 | 66.2527 | 4.6703 | 65.2827 | 82.6708 | 69.8159 | -0.0347 | 0.0044 |
| Tb927.4.3620 | 1.8745 | 1.3521 | 130.7675 | 59.1021 | 39.9101 | 36.1636 | -0.0486 | 0.0043 |
| Tb927.9.14100 | 131.2133 | 22.9856 | 42.0324 | 34.7659 | 82.6708 | 76.0943 | 0.0268 | 0.0039 |
| Tb927.4.790 | 1.8745 | 112.2240 | 4.6703 | 30.5168 | 48.8695 | 38.4238 | 0.0389 | 0.0037 |
| Tb927.10.8870 | 251.1798 | 251.4899 | 98.0756 | 199.3246 | 210.9531 | 202.1646 | -0.0157 | 0.0031 |
| Tb927.5.3510 | 1149.0537 | 932.9463 | 990.0966 | 904.3003 | 1098.7482 | 1045.9822 | 0.0110 | 0.0030 |
| Tb927.10.12330 | 41.2385 | 39.2108 | 70.0540 | 43.2643 | 50.4984 | 54.2454 | -0.0138 | 0.0026 |
| Tb927.7.5300 | 106.8451 | 8.1126 | 116.7567 | 71.4633 | 73.3042 | 81.1170 | 0.0212 | 0.0025 |
| Tb927.7.6890 | 84.3514 | 94.6467 | 4.6703 | 98.8897 | 36.2448 | 54.7477 | -0.0228 | 0.0025 |

| | | | | | | | | |
|---|---|---|---|---|---|---|---|---|
| Tb927.11.15610 | 3.7490 | 25.6898 | 4.6703 | 8.1120 | 13.8463 | 14.8170 | -0.0236 | 0.0025 |
| Tb927.9.11970 | 185.5731 | 4.0563 | 340.9295 | 129.4065 | 224.3922 | 165.2476 | 0.0244 | 0.0024 |
| Tb927.11.1710 | 88.1004 | 22.9856 | 256.8647 | 152.5838 | 112.3997 | 102.9658 | -0.0197 | 0.0024 |
| Tb927.11.7070 | 1.8745 | 127.0970 | 140.1080 | 120.9082 | 50.9057 | 91.6647 | 0.0241 | 0.0024 |
| Tb927.1.2340 | 9.3724 | 35.1545 | 42.0324 | 25.1087 | 43.5753 | 17.3284 | -0.0177 | 0.0024 |
| Tb927.10.15020 | 48.7364 | 151.4348 | 4.6703 | 40.9465 | 80.6346 | 89.4045 | -0.0197 | 0.0022 |
| Tb927.6.2040 | 31.8661 | 150.0827 | 126.0972 | 197.3932 | 37.0593 | 76.3454 | -0.0152 | 0.0018 |
| Tb927.4.2710 | 1.8745 | 75.7174 | 98.0756 | 25.4950 | 70.8607 | 79.8613 | -0.0172 | 0.0015 |
| Tb927.8.6660 | 71.2301 | 56.7880 | 4.6703 | 33.9933 | 65.5665 | 35.1591 | 0.0142 | 0.0015 |
| Tb927.9.2220 | 14.9958 | 187.9414 | 186.8107 | 107.3881 | 129.9113 | 147.6681 | 0.0128 | 0.0014 |
| Tb927.8.7870 | 108.7196 | 87.8862 | 130.7675 | 93.8680 | 112.8070 | 116.2761 | 0.0065 | 0.0014 |
| Tb927.9.1420 | 67.4811 | 16.2252 | 9.3405 | 56.7843 | 16.6971 | 20.5932 | 0.0128 | 0.0014 |
| Tb927.11.3720 | 181.8242 | 312.3342 | 154.1188 | 208.5955 | 251.2704 | 195.3840 | -0.0065 | 0.0012 |
| Tb927.2.3970 | 543.5980 | 221.7438 | 308.2376 | 351.1358 | 321.3167 | 397.0463 | 0.0063 | 0.0011 |
| Tb927.4.1470 | 2931.6802 | 3860.2344 | 4908.4508 | 4175.7738 | 3758.0609 | 3791.6542 | -0.0036 | 0.0005 |
| Tb927.10.7400 | 933.4890 | 250.1378 | 499.7186 | 579.0458 | 548.9669 | 549.7371 | 0.0048 | 0.0005 |
| Tb927.11.3410 | 121.8409 | 1.3521 | 9.3405 | 31.2893 | 38.2811 | 63.0352 | 0.0107 | 0.0005 |
| Tb927.11.5190 | 391.7654 | 260.9546 | 354.9403 | 383.9703 | 275.2979 | 348.0748 | -0.0016 | 0.0002 |
| Tb927.1.5000 | 7.4979 | 219.0396 | 163.4593 | 118.2041 | 125.0244 | 145.6590 | 0.0026 | 0.0002 |
| Tb927.9.12400 | 29.9916 | 239.3210 | 177.4702 | 156.4467 | 167.3779 | 121.8011 | 0.0028 | 0.0002 |
| Tb927.11.10800 | 166.8283 | 74.3653 | 205.4918 | 190.8263 | 138.0562 | 113.5136 | 0.0019 | 0.0002 |
| Tb927.4.3370 | 326.1588 | 461.0648 | 126.0972 | 271.5605 | 301.7689 | 345.0611 | 0.0001 | 0.0000 |
| Tb927.1.760 | 84.3514 | 381.2911 | 219.5026 | 352.2947 | 175.9300 | 157.7135 | 0.0005 | 0.0000 |
| Tb927.10.6200 | 54.3598 | 179.8288 | 51.3729 | 93.8680 | 83.8926 | 111.5045 | -0.0001 | 0.0000 |
