## Supplementary material for "Forward genetic analysis of anti-trypanosomal nitroaromatic drugs reveals novel genes and pathways of survival": List of all ORFs identified as OVR from TbIEL nitroaromatic screening with known or putative function

| GENE ID_ALL | BENZ_log2FCDseq | BENZ_-log10(padj) | NIF_log2FCDseq | NIF_-log10(padj) | FEX_log2FCDseq | FEX_-log10(padj) | Product Description | NAME | LOC_ALLSOURCES | GO_CAT_FULL | GO_SIMPLE |
|---|---|---|---|---|---|---|---|---|---|---|---|
| Tb927.10.4050 | 0.0000 | 0.0000 | 6.6667 | 7.0295 | 4.8323 | 2.9752 | serine C-palmitoyltransferase (EC 2.3.1.50) | -- | ER | Biosynthesis, Fatty acids | Biosynthesis |
| Tb927.11.14010 | 1.2783 | 0.5338 | 4.9898 | 22.7508 | 5.0695 | 4.1057 | Enterobactin synthase component D (4'-phosph | -- | MITO | Biosynthesis, magnesium associated | Biosynthesis |
| Tb927.11.9360 | 3.7775 | 4.2285 | 5.4253 | 51.8871 | 3.9917 | 16.0130 | 4-hydroxybenzoate polyprenyltransferase, mito | -- | MITO | Biosynthesis, mitochondria, ubiquinone | Biosynthesis |
| Tb927.10.11590 | 7.5700 | 5.0424 | 3.3728 | 2.6771 | 4.2159 | 3.1990 | Nicotinate phosphoribosyltransferase 2 (NAPR | -- | CYTO & FLAG | Biosynthesis, NAD | Biosynthesis |
| Tb927.5.2080 | 5.2201 | 6.3260 | 6.0804 | 78.9908 | 6.7499 | 15.3461 | Inosine-5'-monophosphate dehydrogenase (IM | IMPD | GLYCOSOMAL & NUCLEOLUS | Biosythesis, guanine nucleotides | Biosynthesis |
| Tb927.11.9160 | 6.8220 | 12.9519 | 7.0964 | 46.5979 | 4.7784 | 5.3008 | Pachytene checkpoint protein 2 homolog (Hum | -- | CYTO | Cell cycle | Cell cycle |
| Tb927.10.15690 | 4.0757 | 14.5635 | 5.6014 | 69.2196 | 3.5002 | 5.3767 | Anaphase-promoting complex subunit 10 | DOC1 | CYTO & FLAG | Cell cycle | Cell cycle |
| Tb927.7.4830 | 5.4103 | 26.5709 | 4.9125 | 38.1776 | 2.5777 | 3.0834 | kinesin, putative | -- | FLAG, axoneme | Cell cycle | Cell cycle |
| Tb927.7.2870 | 0.0000 | 0.0000 | 5.2245 | 4.4924 | 4.3166 | 1.8663 | Histone H2AX (H2a/x) (Histone H2A.X) | -- | NUC | Cell cycle, chromosome | Cell cycle |
| Tb927.7.3080 | 2.9994 | 5.4764 | 5.1366 | 15.5592 | 1.5099 | 1.1555 | Kinetochore interacting protein 4 | KKIP4 | NUC | Cell cycle, chromosome | Cell cycle |
| Tb927.1.1660 | 7.3840 | 30.2813 | 5.5810 | 31.7361 | 2.6151 | 3.6886 | N-acetyltransferase ESCO acetyl-transferase d | -- | NUC, nucleoplasm, & K | Cell cycle, chromosome maintenance | Cell cycle |
| Tb927.11.6960 | 3.0507 | 2.6044 | 6.1502 | 96.8517 | 3.4471 | 4.1429 | Autophagy related 16-like 1 | ATG16 | CYTO | Cell Death | Cell Death |
| Tb927.3.2070 | 9.0547 | 10.5579 | 5.0363 | 35.9894 | 1.8789 | 1.3773 | hypothetical protein, conserved | TZP151 | BASAL BODY | Cell Structure | Cell Structure |
| Tb927.5.3280 | 7.4848 | 43.9334 | 5.4862 | 64.3893 | 2.4969 | 1.8867 | Basal body protein | BBP135 | BASAL BODY | Cell Structure | Cell Structure |
| Tb927.10.4540 | 9.8336 | 10.7081 | 9.3282 | 23.2362 | 4.5863 | 2.2911 | Actin-related protein 2/3 complex subunit 3 | -- | CYTO | Cell Structure | Cell Structure |
| Tb927.4.4750 | 5.1462 | 9.2493 | 6.0823 | 31.6018 | 3.6082 | 4.4055 | hypothetical protein, conserved | -- | CYTO | Cell Structure | Cell Structure |
| Tb927.5.3860 | 5.3258 | 4.0825 | 6.5957 | 31.5007 | 3.1841 | 3.6604 | tubulin--tyrosine ligase-like protein 1 | TTLL1 | CYTOSKELETON & CELL TIP | Cell Structure | Cell Structure |
| Tb927.7.7190 | 4.1442 | 3.1598 | 5.7508 | 11.1427 | 4.5010 | 2.7994 | hypothetical protein, conserved | -- | MICROTUBLES | Cell Structure | Cell Structure |
| Tb927.4.2870 | 6.9446 | 19.0868 | 5.8650 | 63.7517 | 2.7727 | 2.2343 | hypothetical protein, conserved | -- | SPINDLE POLE | Cell Structure | Cell Structure |
| Tb927.1.2420 | 9.6724 | 31.3562 | 8.0417 | 41.1732 | 4.4751 | 4.5843 | endonuclease/exonuclease/phosphatase famil | -- | CYTO & FLAG & NUC | DNA Repair | DNA Repair |
| Tb927.6.4650 | 6.2630 | 22.4829 | 6.5219 | 63.8920 | 3.7122 | 7.4297 | UV excision repair RAD23 protein, putative | -- | CYTO & FLAG & NUC | DNA Repair | DNA Repair |
| Tb927.10.2520 | 11.4892 | 42.7942 | -0.3945 | 0.1926 | 0.4210 | 0.0694 | PrimPol-like protein 2 | PPL2 | NUC | DNA Repair, Cell cycle, Redox | DNA Repair |
| Tb927.9.1680 | 5.9551 | 7.2458 | 6.4858 | 34.9036 | 3.7312 | 4.3748 | Lys-63-specific deubiquitinase BRCC36 (EC 3. | -- | CYTO | DNA Repair, Cell Cycle | DNA Repair |
| Tb927.9.6940 | 5.0599 | 4.8679 | 0.0000 | 0.0000 | 0.0000 | 0.0000 | DNA topoisomerase type IB small subunit | -- | NUC | DNA Repair, Chromosome | DNA Repair |
| Tb927.9.2800 | 0.0000 | 0.0000 | 6.3887 | 5.9438 | 7.8638 | 10.4830 | hypothetical protein, conserved | -- | ENDOCYTIC | DNA Repair, methyltransferase, methly | DNA Repair |
| Tb927.6.1760 | 8.3466 | 26.3557 | 8.5598 | 39.1059 | 5.7321 | 6.0436 | KU80 protein | KU80 | NUC | DNA Repair, Telomeres | DNA Repair |
| Tb927.7.2310 | 5.4570 | 6.8711 | 5.1908 | 50.9677 | 2.2455 | 2.5151 | DNA primase small subunit (EC 2.7.7.-) (DNA p | -- | NUC | DNA Replication | DNA Replication |
| Tb927.10.15670 | 3.7897 | 3.1378 | 5.4683 | 34.2968 | 3.4806 | 3.7372 | diacylglycerol kinase, putative | -- | ENDOCYTIC | Fatty acid biosynthesis, Kinase, Vesicu | Fatty acids |
| Tb927.2.4930 | 4.3507 | 1.8853 | 5.7782 | 21.1843 | 4.1156 | 6.2600 | Isoamyl acetate-hydrolyzing esterase 1 homolo | -- | CYTO & FLAG | Fatty acids, metabolism | Fatty acids |
| Tb927.8.590 | 0.0000 | 0.0000 | 5.6271 | 17.5060 | 4.4762 | 5.3371 | carnitine O-palmitoyltransferase, putative | -- | GLYCOSOMAL | Fatty acids, metabolism | Fatty acids |
| Tb927.11.1070 | 5.5755 | 18.3709 | 4.9439 | 37.3192 | 2.8902 | 2.9091 | glycosomal transporter (GAT3), putative | GAT3 | GLYCOSOMAL | Fatty acids, oxidation | Fatty acids |
| Tb927.11.2830 | 5.0189 | 13.1067 | 5.3628 | 82.7894 | 0.0000 | 0.0000 | hypothetical protein, conserved | -- | FLAG, axoneme | Flagellum | Flagellum |
| Tb927.5.2850 | 6.9324 | 33.9400 | 5.5823 | 59.7657 | 2.7512 | 3.1249 | radial spoke protein RSP2, putative | RSP2 | FLAG, axoneme | Flagellum | Flagellum |
| Tb927.6.3920 | 6.4359 | 5.3357 | 6.8035 | 30.2337 | 3.7661 | 3.5560 | Elongin-B (EloB) (Elongin 18 kDa subunit) (RN | -- | FLAG, axoneme | Flagellum | Flagellum |
| Tb927.9.3030 | 7.2349 | 17.4325 | 5.8757 | 28.4675 | 4.3513 | 4.5006 | hypothetical protein, conserved | -- | FLAG, axoneme | Flagellum | Flagellum |
| Tb927.8.4050 | 0.0000 | 0.0000 | 7.4375 | 24.7624 | 0.0000 | 0.0000 | FLA1-binding protein | FLA1-BP2 | FLAG, FAZ | Flagellum | Flagellum |
| Tb927.8.4100 | 1.7986 | 0.2658 | 7.2955 | 16.7821 | 0.0000 | 0.0000 | FLA1-binding protein | FLA1BP-1 | FLAG, FAZ | Flagellum | Flagellum |
| Tb927.10.630 | 6.4921 | 11.8963 | 5.0704 | 4.0396 | 3.0633 | 4.5015 | hypothetical protein, conserved | -- | FLAG, Hook complex | Flagellum | Flagellum |
| Tb927.9.9730 | 0.0000 | 0.0000 | 8.1408 | 12.9034 | 5.1124 | 3.1990 | Flagellar pocket protein FP45 | FP45 | FLAG, Hook complex | Flagellum | Flagellum |
| Tb927.10.14400 | 5.1892 | 3.8252 | 5.5270 | 10.0732 | 4.2826 | 3.3275 | hypothetical protein, conserved | -- | FLAG, hook, FAZ | Flagellum | Flagellum |
| Tb927.8.1550 | 7.5608 | 31.6598 | 7.6211 | 92.5471 | 4.4381 | 7.6217 | At5g13560 (Structural maintenance of chromos | PFC3 | FLAG, paraflagellar rod | Flagellum | Flagellum |
| Tb927.10.4600 | 5.9892 | 15.5089 | 6.3640 | 49.0825 | 4.4026 | 5.4363 | SET domain protein 7, putative | SET7 | FLAG, paraflagellar rod, cell tip, cyto | Flagellum | Flagellum |
| Tb927.10.14880 | 7.2985 | 18.1206 | 6.1473 | 23.6738 | 3.2859 | 2.4175 | C2H2-type domain-containing protein | CEP104 | FLAG | Flagellum, assembly | Flagellum |
| Tb927.10.13513 | 5.1285 | 7.8679 | 5.4325 | 26.4915 | 3.7494 | 5.7175 | Protein dpy-30 homolog (Dpy-30-like protein) ( | -- | CYTO & FLAG, axoneme | Flagellum, methyltransferase | Flagellum |
| Tb927.10.11800 | 5.1939 | 4.1088 | 4.0432 | 5.0921 | 2.0968 | 0.9363 | Transmembrane protein | ?Ax_dynei | FLAG | Flagellum, motility | Flagellum |
| Tb927.11.7240 | 5.5825 | 8.5724 | 3.4104 | 4.7718 | 0.0000 | 0.0000 | Dynein regulatory complex subunit 2 (Coiled-co | DCR2 | FLAG, axoneme | Flagellum, motility | Flagellum |
| Tb927.4.660 | 5.1194 | 15.3553 | 5.1947 | 77.6869 | 1.4531 | 0.7486 | dynein axonemal intermediate chain 7-like, put | IC97 | FLAG, axoneme | Flagellum, motility | Flagellum |
| Tb927.6.1660 | 4.6813 | 4.6374 | 6.7026 | 25.0914 | 5.5723 | 9.3973 | outer dynein arm docking complex protein 4 | pDC4 | FLAG, axoneme | Flagellum, motility | Flagellum |
| Tb927.10.11130 | 6.8184 | 29.9847 | 7.0171 | 48.0692 | 5.5105 | 5.4272 | SET domain protein 4 | SET4 | CYTO | Gene Expression, histone methylation | Gene Expression |
| Tb927.10.540 | 2.7491 | 2.5338 | 5.3487 | 32.0049 | 0.0000 | 0.0000 | DEAD-box ATP-dependent RNA helicase 56 (E | SUB2 | NUC | Gene Expression, mRNA | Gene Expression |
| Tb927.11.14190 | 5.4073 | 19.7494 | 5.7633 | 59.7353 | 2.8132 | 4.5740 | Staphylococcal nuclease domain-containing pr | TDR1 | CYTO & FLAG & NUC | Gene Expression, ncRNA | Gene Expression |
| Tb927.11.6240 | 5.4953 | 11.6249 | 5.9565 | 51.4578 | 4.2898 | 9.7511 | hypothetical protein, conserved | -- | CYTO | Gene Expression, posttranscriptional | Gene Expression |
| Tb927.2.4440 | 6.4166 | 5.1333 | 3.8589 | 2.9233 | 3.3932 | 1.6250 | hypothetical protein | -- | CYTO | Gene Expression, posttranscriptional | Gene Expression |
| Tb927.8.7760 | 2.8936 | 4.7013 | 5.1625 | 103.4979 | 3.0838 | 6.5541 | hypothetical protein, conserved | -- | CYTO | Gene Expression, posttranscriptional | Gene Expression |
| Tb927.11.360 | 4.8019 | 4.3905 | 5.6682 | 45.7604 | 6.4298 | 12.9285 | Diphthine--ammonia ligase (EC 6.3.1.14) (Diph | -- | CYTO & FLAG & NUC | Gene Expression, posttranscriptional | Gene Expression |
| Tb927.6.600 | 6.3670 | 17.5768 | 6.3651 | 37.0440 | 5.3134 | 6.5245 | CCR4-NOT transcription complex subunit 8 (EC | CAF1 | CYTO & FLAG & NUC | Gene Expression, posttranscriptional | Gene Expression |
| Tb927.10.12100 | 7.6934 | 5.3152 | 0.0000 | 0.0000 | 0.0000 | 0.0000 | RNA-binding protein 7B | RBP7B | CYTO & NUC | Gene Expression, posttranscriptional | Gene Expression |
| Tb927.10.9330 | 6.3228 | 13.7459 | 5.1471 | 68.7621 | 3.6632 | 3.8797 | hypothetical protein, conserved | -- | GLYCOSOMAL | Gene Expression, posttranscriptional | Gene Expression |
| Tb927.2.100 | 5.9871 | 3.4319 | 4.7422 | 6.0051 | 5.4070 | 4.2047 | retrotransposon hot spot protein 1 (RHS1), puta | -- | NUC, nucleolus | Gene Expression, retrotransposon | Gene Expression |
| Tb927.4.2030 | 5.5090 | 14.9542 | 6.3588 | 43.0640 | 4.4896 | 9.0779 | Ribonuclease P protein subunit p25-like protei | ALBA4 | CYTO & FLAG & NUC | Gene Expression, RNA maturation | Gene Expression |
| Tb927.2.3480 | 8.9082 | 8.4792 | 0.0000 | 0.0000 | 0.0000 | 0.0000 | transcription elongation factor s-II, putative | TFIIS2-2 | NUC | Gene Expression, Transcription | Gene Expression |
| Tb927.2.5030 | 5.2630 | 8.1228 | 5.0467 | 15.6005 | 2.6082 | 2.4270 | Transcription elongation factor SPT5 | SPT5 | NUC | Gene Expression, Transcription | Gene Expression |
| Tb927.11.470 | 7.7048 | 22.0145 | 6.8863 | 53.6299 | 5.3346 | 4.8388 | Transcription factor IIIB 60 kDa subunit (TFIIIB) | BRF1 | NUC & K | Gene Expression, Transcription | Gene Expression |
| Tb927.6.910 | 1.3655 | 0.6940 | 5.1467 | 29.8208 | 2.1117 | 0.9482 | SET domain protein 18 | SET18 | MITO | Gene expression, transcription, chroma | Gene Expression |
| Tb927.11.5870 | -0.9138 | 0.3334 | -0.4361 | 0.1519 | 9.1121 | 8.2489 | PHD finger/ GNAT domain protein 5 | -- | NUC | Gene expression, transcription, chroma | Gene Expression |
| Tb927.7.2670 | 2.8324 | 1.1795 | 5.6878 | 32.3240 | 5.2240 | 8.5009 | zinc finger protein family member, putative | -- | CYTO | Gene Expression, Translation | Gene Expression |
| Tb927.7.2780 | 4.3881 | 13.3111 | 5.1443 | 39.2379 | 1.4281 | 0.9048 | Expression activator 1 | XAC1 | CYTO | Gene Expression, Translation | Gene Expression |
| Tb927.10.16070 | 5.1006 | 17.6169 | 3.2884 | 24.7919 | 1.3487 | 0.9367 | Eukaryotic translation initiation factor 4E-5 (eIF- | EIF4E2 | CYTO, reticulated | Gene expression, translation initiation | Gene Expression |
| Tb927.8.6880 | 4.8626 | 6.8102 | 5.9604 | 51.4094 | 5.3786 | 7.1613 | translation initiation factor IF-2, putative | -- | MITO | Gene Expression, Translation, Mito | Gene Expression |

| | | | | | | | | | | | |
|---|---|---|---|---|---|---|---|---|---|---|---|
| Tb927.11.14120 | 9.5727 | 49.9135 | 7.7847 | 59.9212 | 4.6022 | 4.2250 | Phenylalanine--tRNA ligase alpha subunit, cyto | -- | CYTO & MITO | Gene Expression, tRNA | Gene Expression |
| Tb927.11.3890 | 5.2243 | 24.8154 | 2.1415 | 6.5191 | 0.4339 | 0.2449 | tRNA (guanine(26)-N(2))-dimethyltransferase ( | -- | NUC | Gene Expression, tRNA | Gene Expression |
| Tb927.10.7560 | -0.0517 | 0.0045 | 7.7161 | 8.6655 | 6.3245 | 5.3397 | tRNA (carboxymethyluridine(34)-5-O)-methyltra | -- | NUC, points | Gene Expression, tRNA | Gene Expression |
| Tb927.10.13240 | 5.7020 | 4.1125 | 0.0000 | 0.0000 | 0.4286 | 0.1271 | hypothetical protein, conserved | -- | ENDOCYTIC | Glycosomal | Glycosomal |
| Tb927.9.2350 | 0.0000 | 0.0000 | 5.1320 | 6.5236 | 3.8747 | 1.6109 | calcium/calmodulin-dependent protein kinase, | -- | CYTO & FLAG | Kinase | Kinase |
| Tb927.11.15080 | 7.8039 | 20.8196 | 6.8257 | 31.2852 | 3.6270 | 4.7334 | Protein kinase | -- | ER & NUC | Kinase | Kinase |
| Tb927.11.4470 | 11.3606 | 23.8811 | 11.6998 | 45.8568 | 10.1295 | 13.1246 | Serine/threonine-protein kinase TIO (EC 2.7.11 | -- | UNK | Kinase | Kinase |
| Tb927.4.420 | 0.3082 | 0.1369 | 6.5969 | 6.9396 | 3.7794 | 1.4310 | non-specific serine/threonine protein kinase (E | TOR2 | CYTO, reticulated | Kinase, autophagy, cell cycle | Kinase |
| Tb927.10.1460 | 5.1321 | 1.1727 | 5.0764 | 4.2013 | 5.1812 | 3.6604 | NEK family Serine/threonine-protein kinase, pu | -- | CYTO | Kinase, Cell cycle, DNA Damage | Kinase |
| Tb927.9.15350 | 3.9459 | 1.6121 | 6.9841 | 16.9529 | 6.2343 | 2.8649 | hypothetical protein, conserved | -- | CYTO & MITO | Mitochondrial | Mitochondrial |
| Tb927.9.9160 | 3.5322 | 1.0956 | 5.4823 | 7.2572 | 5.8381 | 4.5015 | hypothetical protein, conserved | -- | MITO? | Mitochondrial | Mitochondrial |
| Tb927.3.1690 | 8.8740 | 34.1505 | 8.3560 | 147.0385 | 4.8665 | 11.2505 | mitochondrial ATP synthase subunit f | -- | MITO | Mitochondrial, ATP synthase | Mitochondrial |
| Tb927.4.720 | 8.2441 | 29.9336 | 6.0507 | 23.1996 | 5.0828 | 5.5917 | mitochondrial ATP synthase subunit b | -- | MITO | Mitochondrial, ATP synthase | Mitochondrial |
| Tb927.9.13630 | 4.7431 | 7.2308 | 6.1143 | 72.5343 | 3.2374 | 2.5295 | S-adenosyl-L-methionine-dependent methyltra | -- | MITO | Mitochondrial, Gene Expression Reg | Mitochondrial |
| Tb927.3.1590 | 5.4590 | 22.4379 | 4.9683 | 35.6429 | 2.7768 | 2.3379 | mitochondrial RNA binding complex 1 subunit | MRB1590 | MITO | Mitochondrial, RNA | Mitochondrial |
| Tb927.10.2050 | 5.4342 | 12.3415 | 5.6549 | 58.5015 | 0.0000 | 0.0000 | hypothetical protein, conserved | -- | MITO | Mitochondrion | Mitochondrial |
| Tb927.11.12160 | 5.2914 | 11.7728 | 3.8459 | 15.9660 | 3.5695 | 3.4941 | hypothetical protein, conserved | -- | MITO | Mitochondrion | Mitochondrial |
| Tb927.5.2580 | 8.0738 | 39.3565 | 6.2887 | 34.4358 | 10.7972 | 49.7065 | hypothetical protein, conserved | -- | MITO | Mitochondrion | Mitochondrial |
| Tb927.5.2630 | 8.1850 | 25.3980 | 8.0743 | 48.5090 | 4.1893 | 4.8404 | hypothetical protein, conserved | -- | MITO | Mitochondrion | Mitochondrial |
| Tb927.8.3960 | 5.7172 | 5.6459 | 4.1222 | 5.5177 | 3.5816 | 1.7472 | hypothetical protein, conserved | RESC5 | MITO | Mitochondrion | Mitochondrial |
| Tb927.2.5890 | 5.1403 | 10.4417 | 5.7104 | 54.5856 | 3.9131 | 7.7361 | hypothetical protein, conserved | -- | MITO, K | Mitochondrion | Mitochondrial |
| Tb927.9.10520 | 6.3713 | 8.7430 | 6.1700 | 17.9262 | 4.0621 | 4.7334 | MYB/HD-like transcription factor | -- | MITO, K | Mitochondrion | Mitochondrial |
| Tb927.7.7090 | 6.2157 | 5.8565 | 6.5983 | 12.5131 | 4.4061 | 2.2554 | hypothetical protein, conserved | -- | MITO,K | Mitochondrion | Mitochondrial |
| Tb927.4.3700 | 5.5609 | 10.9063 | 4.6288 | 33.5704 | 2.2911 | 4.5643 | hypothetical protein, conserved | -- | MITO, K | Mitochondrion, K | Mitochondrial |
| Tb927.11.10050 | 9.0875 | 27.0518 | 9.7436 | 50.0833 | 7.3541 | 10.1183 | Mitoribosomal LSU assembly factor 19 | mt-LAF19 | MITO, K | Mitochondrion, mitoribosome | Mitochondrial |
| Tb927.7.7330 | 6.0845 | 12.9665 | 6.5913 | 54.5007 | 5.7069 | 13.6529 | DUF2470 domain-containing protein | -- | MITO | Mitochondrion, Redox | Mitochondrial |
| Tb927.5.3040 | 6.4242 | 37.3521 | 6.7317 | 53.7734 | 4.0527 | 8.8895 | MIX protein | -- | MITO | Mitochondrion, respiration | Mitochondrial |
| Tb927.6.1600 | -1.2083 | 0.1813 | 5.5864 | 4.7288 | 5.3574 | 2.8271 | Cytochrome oxidase subunit | -- | MITO | Mitochondrion, respiration | Mitochondrial |
| Tb927.6.1200 | 5.1722 | 5.3489 | 3.7979 | 6.2192 | 3.7424 | 3.0819 | RNA-editing substrate binding complex protein | RESC16 | MITO | Mitochondrion, RNA-editing | Mitochondrial |
| Tb927.11.1080 | 6.2275 | 23.5046 | 7.8448 | 30.4994 | 5.1890 | 12.2931 | Nucleolar protein 60 | NOP60 | NUC, nucleolus | Nucleolus | Nucleolus |
| Tb927.8.840 | 5.9814 | 32.1624 | 6.4056 | 94.5992 | 3.8934 | 2.5393 | WD domain, G-beta repeat \| domain-containing | -- | CYTO | Protein processing | Proteins |
| Tb927.6.400 | 2.4553 | 2.1044 | 5.2061 | 12.1911 | 2.2170 | 1.9136 | Peptidase M20 dimerisation domain-containing | -- | CYTO & FLAG | Protein processing | Proteins |
| Tb927.5.1160 | 4.4906 | 4.8607 | 5.1702 | 27.4954 | 2.1723 | 1.2985 | Degradation arginine-rich protein for mis-foldin | -- | ER | Protein processing, ER | Proteins |
| Tb927.10.13900 | 4.2131 | 9.6089 | 5.9204 | 60.8764 | 3.5260 | 4.5015 | UDP-N-acetylglucosamine transporter (Golgi U | NST1 | CYTO, points | Protein processing, golgi | Proteins |
| Tb927.7.5790 | 12.1580 | 31.3287 | 11.2768 | 35.4057 | 10.3813 | 19.3916 | protein disulfide isomerase, putative | -- | ER | Protein processing, Redox | Proteins |
| Tb927.2.2440 | 5.6323 | 13.6874 | 5.7425 | 63.2743 | 2.0742 | 2.4936 | 26S proteasome non-ATPase regulatory subun | RPN6 | CYTO, NUC | Protein, homeostasis, proteasome | Proteins |
| Tb927.3.780 | 7.7650 | 19.3478 | 6.7224 | 23.6304 | 4.1160 | 3.7411 | Proteasome subunit alpha type-3 | TbPSA7 | CYTO, proteosome | Protein, homeostasis, proteasome | Proteins |
| Tb927.11.5360 | 9.9152 | 39.0039 | 7.6859 | 40.9800 | 4.4702 | 5.8812 | NADP-dependent oxidoreductase domain-cont | -- | CYTO & FLAG | Redox | Redox |
| Tb927.8.2650 | 3.8458 | 2.9088 | 5.7761 | 59.9320 | 1.7732 | 2.3049 | Hydroxyacylglutathione hydrolase GloC (EC 3. | mt-SAF20 | CYTO & MITO & FLAG | Redox | Redox |
| Tb927.7.7510 | 3.8639 | 8.5075 | 5.1333 | 46.1803 | 2.5411 | 2.9561 | GST N-terminal domain-containing protein | -- | CYTO, reticulated | Redox | Redox |
| Tb927.11.10590 | 11.1698 | 85.9229 | 5.3467 | 38.7415 | 12.4923 | 66.6496 | Glutathione S-transferase, C-terminal domain c | -- | MITO | Redox | Redox |
| Tb927.3.4240 | 9.0547 | 10.5579 | 10.4767 | 18.9616 | 7.2157 | 6.5541 | thioredoxin, putative | TRX2 | MITO | Redox | Redox |
| Tb927.7.1140 | 0.0000 | 0.0000 | 7.9822 | 10.9545 | 6.1215 | 4.3599 | Glutathione peroxidase-like peroxiredoxin 2 (E | TDPX3 | CYTO & FLAG & NUC | Redox, glutathione peroxidase activity | Redox |
| Tb927.4.4630 | 5.4000 | 16.7800 | 5.2132 | 45.4629 | 4.2076 | 4.9331 | CHCH domain-containing protein | -- | MITO & CYTO | Redox, mitochondrial | Redox |
| Tb927.11.16870 | 6.5152 | 4.0321 | 3.8483 | 7.9836 | 0.0000 | 0.0000 | NADH dehydrogenase [ubiquinone] 1 alpha su | NDUFA2 | MITO, K | Redox, mitochondrial | Redox |
| Tb927.2.5180 | 6.0894 | 13.6447 | 6.8273 | 21.1564 | 7.7738 | 13.1239 | Aldo-keto reductase family 1 member C1 (EC 1 | -- | MITO, K | Redox, mitochondrial | Redox |
| Tb927.7.4440 | 0.0000 | 0.0000 | 6.0222 | 4.3473 | 6.0669 | 3.1001 | Isoflavone reductase IRL | -- | MITO, K | Redox, mitochondrial | Redox |
| Tb927.9.12680 | 5.7514 | 17.7554 | 4.2193 | 5.5158 | 1.3713 | 0.3866 | NADH ubiquinone oxidoreductase subunit NDU | -- | MITO, K | Redox, mitochondrial | Redox |
| Tb927.9.2310 | 7.6345 | 21.4056 | 7.4716 | 39.9568 | 4.3771 | 3.5789 | zinc finger protein, FYVE/PHD-type, putative | -- | NUC, nucleolus | Signaling | Signaling |
| Tb927.6.430 | 4.9375 | 21.6081 | 5.0404 | 53.3589 | 1.2466 | 0.7553 | receptor-type adenylate cyclase GRESAG 4, pu | ESAG4 | UNK | Signaling, cAMP | Signaling |
| Tb927.11.16210 | 10.8998 | 17.4521 | 10.3684 | 28.7348 | 7.7905 | 8.3611 | cAMP response protein 1 | CARP1 | FLAG | Signaling, cAMP, Flagellum | Signaling |
| Tb927.10.9300 | 0.0000 | 0.0000 | 5.7398 | 5.3654 | 4.7385 | 2.2602 | Adiponectin receptor protein | -- | ER, NUC | Signaling, fatty acid, oxidation | Signaling |
| Tb927.2.5660 | 8.0981 | 45.8918 | 8.1776 | 61.4495 | 5.4835 | 14.2448 | adenylate kinase, putative | ADKA | FLAG, paraflagellar rod | Signaling, Flagellum | Signaling |
| Tb927.10.13450 | 6.2681 | 19.2033 | 6.0001 | 57.5181 | 2.7071 | 1.7670 | hypothetical protein, conserved | -- | CYTO | Signaling, phosphatase | Signaling |
| Tb927.10.6540 | 7.2049 | 39.4104 | 6.3497 | 60.7882 | 2.9157 | 4.2064 | kinetoplastid-specific phospho-protein phospha | -- | CYTO & FLAG | Signaling, phosphatase | Signaling |
| Tb927.8.6860 | 5.6630 | 8.3043 | 5.1860 | 4.2194 | -0.1176 | 0.0229 | High-temperature-induced dauer-formation pro | -- | CYTO & FLAG & NUC | Stress Response, Heat shock | Stress Response |
| Tb927.7.710 | 5.4647 | 14.0412 | 5.2239 | 27.1007 | 2.1467 | 2.6504 | heat shock 70 kDa protein, putative | HSP70 | CYTO & FLAG, axoneme | Stress Response, Heat shock | Stress Response |
| Tb927.10.13710 | 7.1664 | 14.5937 | 5.8125 | 26.9534 | 4.3070 | 4.0516 | Activator of 90 kDa heat shock protein ATPase | -- | CYTO & NUC | Stress Response, Heat shock | Stress Response |
| Tb927.7.7240 | 7.4402 | 18.1187 | 9.2249 | 95.7222 | 7.8657 | 36.6932 | leucine-rich repeat protein (LRRP), putative | -- | FLAG, axoneme | Transport, Flagellum | Transport |
| Tb927.6.3290 | 7.6358 | 8.3073 | 8.2526 | 40.6099 | 5.0234 | 4.2238 | Intraflagellar transport 20 | IFT20 | FLAG, intraflagellar transport particle | Transport, Flagellum | Transport |
| Tb927.11.15870 | 4.5814 | 6.2743 | 6.0187 | 72.7074 | 1.9033 | 0.4564 | VAD1 Analog of StAR-related lipid transfer dom | -- | ER & FLAG, FAZ | Transport, lipids, non-vesicular lipid tra | Transport |
| Tb927.7.530 | 6.8460 | 16.6099 | 3.9265 | 11.1596 | 3.0786 | 2.9707 | FYVE zinc finger, putative | -- | ENDOCYTIC | Transport, metals | Transport |
| Tb927.4.4320 | 9.5011 | 48.2489 | 9.4440 | 49.3450 | 5.4332 | 7.3025 | Protein CutA, chloroplastic | -- | CYTO & FLAG & NUC | Transport, metals, copper | Transport |
| Tb927.3.1450 | 8.6519 | 12.0821 | 9.2247 | 20.8718 | 6.3015 | 4.3748 | Magnesium and cobalt transporter | -- | ER | Transport, Mg2+ | Transport |
| Tb927.3.1530 | 8.7261 | 11.7693 | 9.2158 | 26.4755 | 6.2364 | 4.5570 | Magnesium and cobalt transporter | -- | ER | Transport, Mg2+ | Transport |
| Tb927.4.330 | 3.4762 | 3.4537 | 6.1488 | 24.9063 | 3.9432 | 4.1216 | Cardiolipin-dependent protein 43kDa | CLDP43 | MITO | Transport, mitochondrial, lipids | Transport |
| Tb927.4.4310 | 5.0394 | 16.5767 | 5.0104 | 49.3830 | 0.9613 | 0.5361 | Nucleoporin NUP64 | NUP64 | NUC, pore | Transport, nuclear | Transport |
| Tb927.2.6130 | 8.3788 | 42.3475 | 7.0454 | 91.8547 | 4.9381 | 15.6153 | ABC transporter, putative | -- | CYTO | Transport, peptide | Transport |
| Tb927.2.2940 | -3.3655 | 1.4499 | 5.2690 | 21.1843 | 3.5912 | 6.2513 | MICOS complex subunit 32 | MIC32 | MITO | Transport, protein, miochondrion | Transport |
| Tb927.11.13610 | 5.7875 | 14.0307 | 6.4355 | 77.7352 | 4.7702 | 13.7105 | Rhodanese domain-containing protein | -- | CYTO & FLAG & NUC | Transport, sulfer | Transport |
| Tb927.7.7320 | 6.1186 | 3.1652 | 5.0372 | 10.8058 | 0.0000 | 0.0000 | hypothetical protein, conserved | -- | BASAL BODY | UNK | UNK |

| | | | | | | | | | | |
|---|---|---|---|---|---|---|---|---|---|---|
| Tb927.8.2890 | 7.3651 | 18.3237 | 6.6381 | 74.9216 | 4.4955 | 3.4941 | hypothetical protein, conserved | -- | BASAL BODY | UNK | UNK |
| Tb927.10.9220 | 5.5410 | 5.5029 | 10.3657 | 30.0948 | 8.9205 | 7.7361 | hypothetical protein, conserved | -- | CYTO | UNK | UNK |
| Tb927.2.5440 | **5.2783** | **6.4421** | 5.2687 | 73.9837 | 4.8299 | 11.6898 | hypothetical protein, conserved | -- | CYTO | UNK | UNK |
| Tb927.8.7180 | 7.3328 | 24.7952 | 7.7812 | 29.5993 | 5.7356 | 8.7330 | hypothetical protein, conserved | -- | CYTO | UNK | UNK |
| Tb927.10.5470 | 2.7060 | 2.0864 | 5.0310 | 34.8233 | 4.5039 | 6.2637 | hypothetical protein, conserved | -- | CYTO & FLAG | UNK | UNK |
| Tb927.11.10500 | 6.6063 | 15.3615 | 6.3268 | 28.8710 | 6.4384 | 5.0571 | hypothetical protein, conserved | -- | CYTO & FLAG | UNK | UNK |
| Tb927.6.660 | 10.0360 | 18.3218 | 9.7663 | 21.9926 | 6.0858 | 5.1819 | hypothetical protein, conserved | -- | CYTO & FLAG | UNK | UNK |
| Tb927.10.7320 | 5.4071 | 5.3235 | 7.6753 | 20.4198 | 3.5669 | 2.2486 | hypothetical protein, conserved | -- | CYTO & FLAG & NUC | UNK | UNK |
| Tb927.2.4680 | 6.1826 | 5.4730 | 4.2681 | 5.3492 | -0.9958 | 0.4220 | hypothetical protein, conserved | -- | CYTO & FLAG & NUC | UNK | UNK |
| Tb927.7.1520 | 5.6191 | 12.5281 | 5.1824 | 30.5651 | 3.0960 | 5.0309 | hypothetical protein, conserved | -- | CYTO & FLAG & NUC | UNK | UNK |
| Tb927.1.1090 | 4.2763 | 7.9862 | 5.2985 | 25.5329 | **0.0000** | **0.0000** | hypothetical protein, conserved | -- | CYTO, points | UNK | UNK |
| Tb927.9.8320 | 6.4290 | 4.6882 | 4.4640 | 3.4558 | 0.0000 | 0.0000 | hypothetical protein | -- | ENDOCYTIC | UNK | UNK |
| Tb927.7.1260 | 8.2159 | 44.0985 | 5.7207 | 20.4154 | 2.2881 | 2.1811 | Hypthetical protein | -- | ENDOCYTIC & FLAG, pocket | UNK | UNK |
| Tb927.10.3480 | 6.6902 | 4.3284 | 7.4340 | 27.3227 | 5.7368 | 9.4045 | hypothetical protein, conserved | -- | ER | UNK | UNK |
| Tb927.4.5060 | 3.2683 | 5.3118 | 5.2237 | 59.5176 | 2.4414 | 2.0387 | hypothetical protein | -- | FLAG | UNK | UNK |
| Tb927.4.4500 | 5.1792 | 18.1527 | 5.5716 | 45.7734 | 2.4685 | 1.3867 | hypothetical protein, conserved | -- | FLAG, hook, & CELL TIP | UNK | UNK |
| Tb927.11.2020 | 7.6761 | 5.8035 | 7.3240 | 9.2180 | 4.5039 | 2.5254 | hypothetical protein, conserved | -- | FLAG, pocket | UNK | UNK |
| Tb927.8.4695 | 4.2092 | 8.2307 | 6.0948 | 37.7781 | 3.9235 | 4.8757 | hypothetical protein | -- | FLAG, pocket | UNK | UNK |
| Tb927.11.1750 | 4.9687 | 6.7200 | 6.5744 | 71.6962 | 3.6711 | 7.5249 | hypothetical protein, conserved | -- | GOLGI | UNK | UNK |
| Tb927.8.2420 | -0.7651 | 0.2268 | -0.6194 | 0.2775 | 8.8751 | 27.4936 | hypothetical protein, conserved | -- | UNK | UNK | UNK |
| Tb927.9.17670 | 4.9026 | 1.0084 | 7.2964 | 13.7622 | 6.1527 | 5.7567 | hypothetical protein, conserved | -- | UNK | UNK | UNK |
| Tb927.10.1350 | 4.9910 | 10.7073 | 5.1975 | 31.1540 | 3.2117 | 3.3133 | hypothetical protein, conserved | -- | CYTO, patchy | UNK, endocytic? | UNK |
| Tb927.10.1990 | 6.5801 | 25.4844 | 6.1866 | 72.6374 | 3.4088 | 3.7891 | major vault protein, putative | MVP | CYTO | Vault Protein | Vault |
| Tb927.10.8560 | 9.9590 | 4.1617 | 9.4490 | 40.8875 | 8.7639 | 12.3432 | small GTPase, putative | RAB23 | BASAL BODY | Vesicular Transport | Vesicular Transport |
| Tb927.10.2690 | 5.1764 | 20.5076 | 5.9848 | 54.9765 | 3.0613 | 5.0309 | Trafficking protein Mon1, putative | -- | CYTO | Vesicular Transport | Vesicular Transport |
| Tb927.10.10020 | 5.1673 | 22.4310 | 4.9269 | 32.8443 | 1.3199 | 1.0286 | Rab5 GDP/GTP exchange factor (Rabex-5), pu | RABEX5 | ENDOCYTIC | Vesicular Transport | Vesicular Transport |
| Tb927.7.6190 | 5.5378 | 3.4162 | 6.7448 | 10.7916 | 5.0153 | 3.4437 | Ring finger domain containing protein, putative | -- | ENDOCYTIC | Vesicular Transport | Vesicular Transport |
| Tb927.8.4490 | 8.3122 | 23.1037 | 4.0198 | 2.4008 | 1.9702 | 0.4333 | hypothetical protein | -- | ENDOCYTIC | Vesicular Transport | Vesicular Transport |
| Tb927.10.12170 | 5.6163 | 9.6456 | 6.0612 | 96.1778 | 3.9671 | 4.4336 | RAB-interacting protein, putative | -- | CYTO | Vesicular Transport, ER | Vesicular Transport |
| Tb927.5.2510 | 4.4051 | 17.9948 | 5.5664 | 86.9286 | 1.9260 | 1.0970 | Transmembrane protein 94 (Endoplasmic retic | -- | ENDOCYTIC | Vesicular Transport, ER | Vesicular Transport |
| Tb927.7.1280 | 8.2608 | 37.0011 | 5.7775 | 21.8115 | 2.4080 | 2.4415 | Hypthetical protein | -- | FLAG & CYTO & ENDOCYTIC | Vesicular Transport, ER | Vesicular Transport |
| Tb927.11.4540 | 5.6674 | 7.7133 | 4.6605 | 17.4476 | 2.7664 | 2.9503 | Anaphase-promoting complex subunit 4 WD40 | NUP48 | NUC, pore | Vesicular Transport, ER | Vesicular Transport |
| Tb927.9.14300 | -2.2407 | 0.3552 | 6.5761 | 12.0904 | 3.3529 | 1.6414 | Golgin-84 | AZI1 | BASAL BODY | Vesicular Transport, Golgi | Vesicular Transport |
| Tb927.1.1560 | 5.1875 | 8.0637 | 0.8168 | 0.4787 | 8.6100 | 25.1582 | Vesicle-fusing ATPase (EC 3.6.4.6) | -- | ENDOCYTIC | Vesicular Transport, Golgi | Vesicular Transport |
| Tb927.4.610 | 4.3701 | 10.9799 | 7.8271 | 62.4011 | 0.0000 | 0.0000 | PX domain containing protein, putative | -- | ENDOCYTIC | Vesicular Transport, Golgi | Vesicular Transport |
| Tb927.11.6930 | 5.9406 | 7.6972 | 5.7290 | 22.7508 | 3.0885 | 3.3573 | Sec20, putative | -- | ER & FLAG, pocket | Vesicular Transport, Golgi | Vesicular Transport |
| Tb927.11.8060 | 3.4810 | 2.5338 | 5.8890 | 39.5605 | 2.8726 | 2.3961 | Vacuole membrane protein 1 (NF-E2-inducible | -- | ER, NUC | Vesicular Transport, Golgi | Vesicular Transport |
| Tb927.5.4500 | 6.7025 | 5.2127 | 7.3718 | 35.0105 | 4.5652 | 3.9987 | Small COPII coat GTPase SAR1A (EC 3.6.5.2) | TbSAR1 | FLAG & MITO & ER | Vesicular Transport, Golgi | Vesicular Transport |
| Tb927.10.2130 | 3.4246 | 1.3341 | 5.0154 | 28.9790 | 3.8674 | 2.6587 | Vps51/Vps67, putative | -- | GOLGI | Vesicular Transport, Golgi | Vesicular Transport |
| Tb927.11.4400 | 0.0000 | 0.0000 | 6.0095 | 10.8163 | 0.0000 | 0.0000 | hypothetical protein, conserved | -- | GOLGI | Vesicular Transport, Golgi | UNK |
| Tb927.9.11130 | 5.9735 | 18.5276 | 5.8713 | 32.7656 | 3.0846 | 4.8053 | Protein unc-50 homolog | -- | GOLGI | Vesicular Transport, Golgi | Vesicular Transport |
| Tb927.9.4530 | 3.9644 | 5.5475 | 5.4270 | 24.4170 | 4.1426 | 4.8299 | hypothetical protein, conserved | -- | NUC | Vesicular Transport, Nuclear | Vesicular Transport |

**REMOVED!**

| | | | | | | | | | | | |
|---|---|---|---|---|---|---|---|---|---|---|---|
| Tb927.1.305 | 7.2877 | 11.1184 | 6.6827 | 22.3346 | 4.4844 | 4.8388 | unspecified product | -- | N/A | N/A | N/A |
| Tb927.1.345 | 7.3246 | 10.9920 | 6.6067 | 22.4005 | 4.3538 | 4.7584 | unspecified product | -- | N/A | N/A | N/A |
| Tb927.10.16400 | 6.2061 | 8.3007 | 4.5353 | 7.1549 | 4.4087 | 3.4977 | variant surface glycoprotein | N/A | N/A | Virulence | NA |
| Tb927.11.20060 | 6.6803 | 8.5103 | 4.8645 | 6.3988 | 4.3726 | 3.1593 | variant surface glycoprotein (VSG), putative | N/A | N/A | Virulence | NA |
| Tb927.5.645 | 5.6731 | 4.8565 | 3.5212 | 1.5011 | 0.0000 | 0.0000 | unspecified product | | ND | UNK | Vesicular Transport |

| Total GO Cat | Description |
|---|---|
| Biosynthesis | Implicated in any biosynthetic process |
| Cell cycle | Implicated in Cell Cycle regulation, includes known cell cycle kinases |
| Cell Death | Cell Death, annotated as apoptosis from GO. May not be conserved |
| Cell Structure | Associated with cellular microtubules or other organization cell structures. Could be flag. |
| DNA Repair, replication | Implicated in DNA break repair, replication, chromosomes, or telomere maintenance |
| Fatty acids | Associated with Fatty acid, lipids, metabolism or transport |
| Flagellum | Associated with flagellar functions or localizations |
| Gene Expression | Any gene expression, transcriptional, posttranscriptional, Translation, regulatory, or other |
| Glycosomal | Glycosomal protein |
| Kinase | Any kinase not already implcated in another process |
| Mitochondrial | Any putative mitochondrial function, not including other CAT |
| NA | VSGs not included |
| Proteins | Associated with protein processing or protein metabolism not already inclued in Vesicular transport |
| Redox | Associated with Redox biology |
| Signaling | Implicated in signaling networks but not already in kinases or similar set |
| Stress Response | Implicated in response to stress, mostly heat shock or xenobiotics |
| Transport | Transport of molecules not included in vesicular transport, mostly metals |
| UNK | No Putative Functional Category |
| Vault | Major Vault protein, xenobiotic stress |
| Vesicular Transport | Implicated in vesicle meditated transport |
